# Developmental glucocorticoid excess latently sensitises preoptic neuroendocrine subpopulations to acute stress in adulthood

**DOI:** 10.64898/2026.12.12.773197

**Authors:** Min-Kyeung Choi, Anna Tochwin, Alberto Perez Posada, Jordi Solana, Soojin Ryu

## Abstract

Developmental glucocorticoid overexposure is a risk factor for lifelong vulnerability to stress-related disorders, but how early exposure alters adult stress responses, and in which cells, remains unresolved. In an optogenetic zebrafish model, adults exposed to excess glucocorticoid during development mount higher cortisol responses to acute stress. Single-nucleus multiomic profiling of the preoptic area identifies discrete neuroendocrine subpopulations recruited by acute stress. Basal transcription in these subpopulations and enhancer marks in preoptic area are unchanged, except H3K27ac at the glucocorticoid-target gene *fkbp5*, yet their stress-evoked transcription is amplified. Network inference predicts that stress-responsive networks contain more regulators and targets, including immediate early genes. Pharmacological manipulation of Npffr and Sat1 signalling, and CRISPR/Cas9 disruption of *npffr2a*, *ptp4a2b* and *sat1a.2*, lower the cortisol response without affecting controls. Our results show that early-life glucocorticoid exposure leaves a latent state, detectable after stress and concentrated in defined neuroendocrine cell types, that remains pharmacologically accessible in adulthood.

## Introduction

Glucocorticoids (GCs) are evolutionarily conserved steroid hormones that serve as the principal endocrine effectors of the hypothalamic-pituitary-adrenal axis (HPA-axis), coordinating physiological and behavioural responses to stress while regulating metabolism, growth and tissue development^1^. Acting through the glucocorticoid receptor (GR) and the higher-affinity mineralocorticoid receptor (MR), GCs regulate gene expression in a dose-, time-, and context-dependent manner^2^. During development, GC signalling is essential for organ maturation and neural circuit formation^3, 4^, but excessive or mistimed GC exposure can disrupt these processes and produce long-lasting changes in physiology and behaviour^5^.

Developmental glucocorticoid (GC) excess occurs in several clinically relevant settings, including maternal stress-associated increases in foetal GC exposure^5^, antenatal corticosteroid treatment for threatened preterm birth^6^, and congenital adrenal hyperplasia^7^. Longitudinal studies indicate that children exposed to excess GC during development exhibit persistent alteration in HPA-axis function and heightened stress reactivity extending^8^ from infancy through adolescence^9, 10, 11^. However, because synthetic GC exposure affects multiple peripheral organs and can have poor brain penetration, these studies provide limited insight into central mechanisms through which early GC perturbation is established in brain circuits^12^.

Experimental manipulation of developmental GC levels in animal models has been instrumental in demonstrating that early endocrine perturbation is sufficient to induce persistent stress dysregulation and brain circuit changes. In rodents, developmental exposure to corticosterone or synthetic GCs disrupts neuronal development and synaptic maintenance and induces persistent alterations in HPA-axis function and stress-related behaviours^13, 14, 15^. These phenotypes are accompanied by changes in the expression of corticotropin-releasing hormone (CRH), GR, and MR within the hippocampus, hypothalamus, and paraventricular nucleus (PVN)^16, 17^. Likewise direct GC delivery to the PVN is sufficient to induce persistent dysregulation of the HPA-axis^18^. Similar observations have emerged in zebrafish, where developmental cortisol exposure in zebrafish programmes Hypothalamo-pituitary-interrenal (HPI)-axis gene expression and larval stress responses^19^, while early-life cortisol elevation leads to enduring alteration in adult behaviour, endocrine function, and stress reactivity^20, 21^. Across vertebrate models, these studies indicate that developmental GC overexposure establishes a persistent vulnerability extending into adulthood, yet the underlying cellular and regulatory mechanisms remain largely unknown.

The hypothalamus is uniquely positioned to encode such long-term adaptations because it integrates neural, endocrine, and hormonal feedback signals to regulate HPA-axis activity. Within the hypothalamic paraventricular nucleus (PVN), neuroendocrine cells integrate convergent limbic and brainstem inputs with circulating GC feedback through GR and MR to control pituitary hormone release^22^. Corticotropin-releasing hormone (CRH) and arginine vasopressin (AVP)-expressing neurons initiate endocrine stress responses, while somatostatin (SST)- and oxytocin (OXT)-expressing populations provide additional modulatory controls^23, 24^. Consistent with a central role for the hypothalamus in developmental programming, rodent early life stress (ELS) paradigms induce alterations in CRH expression, synaptic input onto CRH neurons, and epigenetic remodelling of the *Crh* and *Avp* promoters^25, 26, 27^. However, because ELS paradigms typically combine GC elevation with concurrent maternal, sensory, immune and metabolic perturbations, it remains difficult to determine which effects are attributable to GC exposure and which arise from the broader stress context. The specific hypothalamic neuroendocrine populations that carry this persistent vulnerability, and the molecular mechanisms by which early endocrine perturbations change later responses to stress, remain unresolved.

To isolate the contribution of developmental GC elevation, we previously developed a transgenic zebrafish line, *Tg(star:bPAC-2A-tdTomato)^uex300^*, in which expression of a light-activated adenylyl cyclase (bPAC) in the interrenal gland elevates endogenous cortisol during development while largely avoiding the confounds associated with naturalistic stress paradigms^21^. Adult transgenic animals display altered transcriptional and endocrine responses to acute stress despite largely intact basal stress physiology, revealing a latent vulnerability that emerges only upon subsequent challenge^21^. This model therefore provides an opportunity to determine how developmental endocrine disruption becomes durably encoded within hypothalamic stress circuits.

Here, we combined this developmental GC overexposure (dGC-OE) model with acute stress challenge^21^ and single-nucleus multiomic profiling (snRNA-seq and snATAC-seq) of the adult zebrafish preoptic area (POA), which contains a region homologous to the mammalian hypothalamic paraventricular nucleus (PVN)^28^. We mapped the molecular diversity of POA neuroendocrine populations at single-cell resolution and characterised their stress-responsive states through integrated analyses of gene expression and chromatin accessibility. Gene co-expression and regulatory network analyses identified transcriptional modules and candidate regulators that distinguish dGC-OE from control responses. This allowed us to identify neuroendocrine subpopulations recruited by acute stress, determine how developmental GC excess alters their responses, and to search for the regulatory and chromatin features underlying this persistent sensitisation. Finally, we tested prioritised pathways pharmacologically and genetically for a role in the adult endocrine stress response. Throughout ’predicted’ denotes computationally inferred results (co-expression communities, ANANSE (analysis algorithm for networks specified by enhancers) networks and influence scores, motif enrichment and peak-gene links), whereas ’measured’ and ’demonstrated’ denote transcript, chromatin accessibility, cortisol, behavioural and imaging data.

## Results

### Multiome profiling of the preoptic area resolves cell types

We previously established a double-hit stress paradigm in zebrafish that combines transgenic expression of *Beggiatoa* photoactivated adenylyl cyclase (bPAC) in the interrenal gland with acute stress in adulthood^21^ (Fig. 1a, Supplementary Fig. 1a). During the optically transparent phase of development, ambient light-driven activation of bPAC in transgene-positive fish (bPAC+) produced sustained elevations of endogenous cortisol during the diurnal light period, with the largest fold change relative to controls at larval stages and a gradual decline to basal values comparable to wild-type controls by approximately three months post-fertilisation^21^, providing a model of dGC-OE. In adulthood, fish were exposed to a predator-like visual stimulus (looming dots, LD)^21^. Consistent with our previous findings, adult bPAC+ fish had higher whole-body cortisol than bPAC- siblings^21^ (Fig. 1b). LD administration requires handling, which raised cortisol more in bPAC+ fish than in bPAC- fish, so the LD-evoked fold change was numerically smaller in bPAC+ fish (2.0- versus 2.6-fold in females, 1.1- versus 1.9-fold in males), although the mean post-LD cortisol was still higher in bPAC+ fish (46.1 versus 25.3 ng/g in females, 35.5 versus 14.1 ng/g in males; Supplementary Note 1.1). Because males showed higher cortisol after handling and the LD-evoked rise was significant only in females, we carried out the downstream analyses in females. In the time course analysis (Fig. 1c), cortisol in bPAC+ female fish was 1.6- to 1.8-fold that of wild-type controls at 5, 15 and 30 min, but no comparison remained significant after adjustment for multiple testing (Dunnett tests with Holm adjustment; Supplementary Note 1.2). To determine at which level of the hypothalamo-pituitary-interrenal (HPI) axis, the zebrafish counterpart of the mammalian HPA axis, this endocrine hypersensitivity arises, we first tested pituitary-interrenal responsiveness directly by administering CRH. CRH raised cortisol 3.5-fold in bPAC+ fish and 3.6-fold in wild-type fish (bPAC+ to wild-type ratio after CRH 1.03, 95% CI 0.55 to 1.95; Supplementary Fig. 1b; Supplementary Note 1.3), suggesting that pituitary-interrenal responsiveness to CRH is preserved in our dGC-OE model.

**Figure 1.**
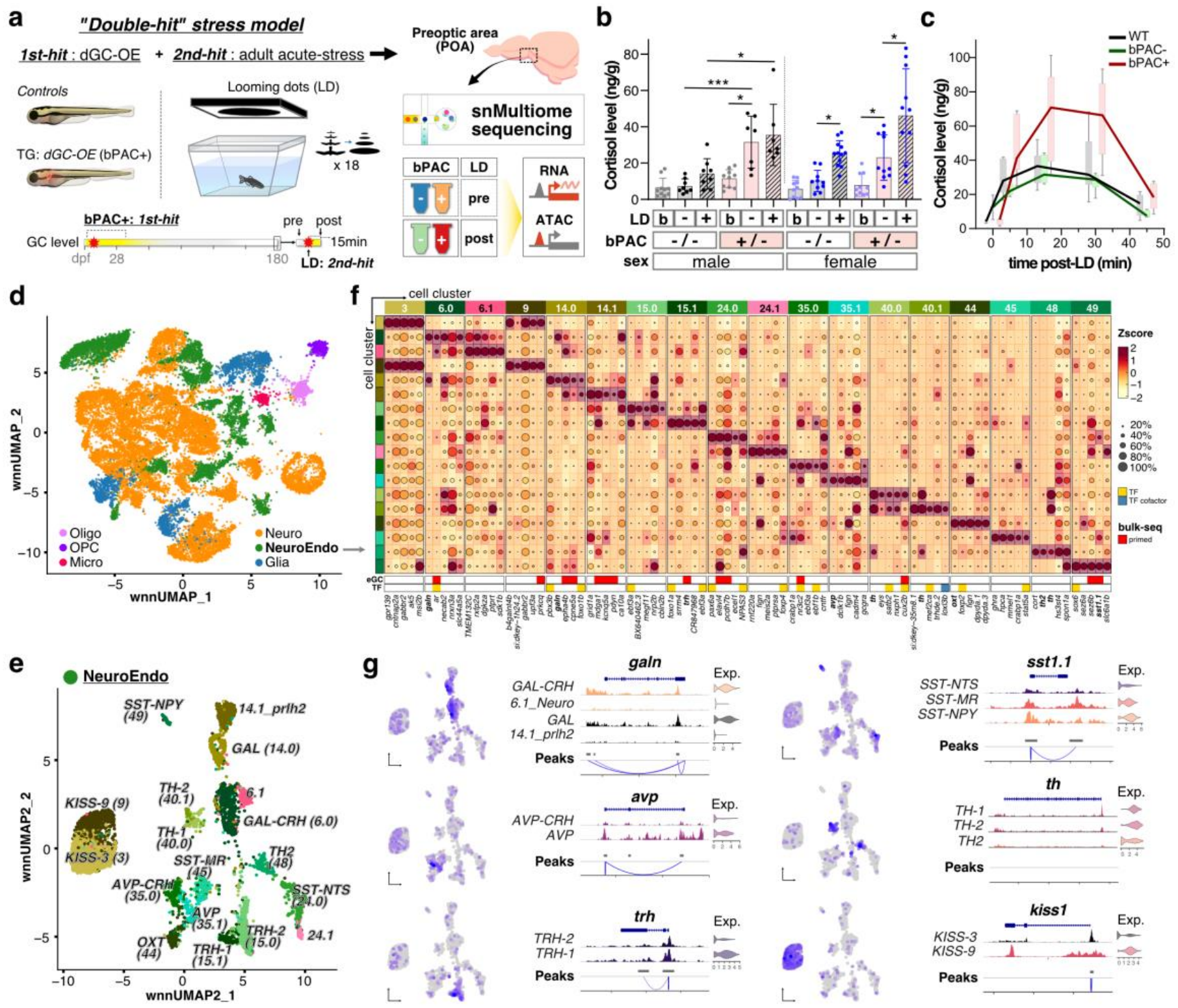
Single-nucleus multiome profiling identifies and classifies preoptic neuroendocrine populations in zebrafish. **a** Double-hit paradigm and workflow. First hit: developmental glucocorticoid overexposure (dGC-OE) by activation of *Beggiatoa* photoactivated adenylyl cyclase (bPAC) during daytime throughout larval and juvenile development, with the largest fold change relative to controls at larval stages, and declining thereafter to basal values comparable to wild-type controls by approximately three months post-fertilisation^21^. Second hit: adult looming-dot (LD) stimulation. Preoptic area (POA) tissue of control (*Tg(oxt:EGFP)^wz01^*) and bPAC+ fish was collected before and 15 min after LD (four libraries) for snMultiome analysis. **b** Whole-body cortisol of 113 fish (each sampled once; n = 7 to 12 per group) in basal (b, before handling), mock (-, handled and moved to the LD arena without LD) and post-LD (+) conditions; +/-, bPAC+ (hemizygous); -/-, bPAC- (no transgene). Bars, mean; error bars, SD; dots, fish (raw values). Three-way ANOVA with Tukey-Kramer tests; brackets, adjusted *p < 0.05, ***p < 0.001 (Supplementary Note 1.1, Supplementary Table 14). **c** Cortisol of WT (wild-type), bPAC- and bPAC+ females at 0, 5, 15, 30 and 45 min; independent animals, n = 6 per genotype and time (0 min, before handling: n = 2, 2 and 4). Dunnett tests against WT at each time (Supplementary Note 1.2). Lines, medians; boxes, interquartile range; whiskers, minimum to maximum. **d** UMAP of POA nuclei coloured by broad cell type (integrated RNA-ATAC data): neurons (Neuro), neuroendocrine cells (NeuroEndo), oligodendrocytes (Oligo), oligodendrocyte progenitor cells (OPCs), microglia (Micro) and other glia (Glia; astroglia, radial glia and ependymal-like cells). **e** UMAP of neuroendocrine cells only. **f** Top five marker genes per hNEN cluster. Red, markers among brain-wide dGC-OE-primed genes identified from previous bulk RNA-seq^21^; yellow, transcription factors; blue, transcriptional co-factors. **g** Chromatin accessibility and gene expression of key neuropeptidergic genes within specific hNEN subpopulations (integrated RNA-chromatin classification); UMAPs of marker-gene expression (Supplementary Data 1) and coverage plots of chromatin accessibility at marker loci (Supplementary Data 2). Cluster abbreviations are defined in Supplementary Table 3.

This raised the possibility that the exaggerated cortisol response seen in these fish may originate at or upstream of the preoptic level. To test this, we combined single-nucleus multiomic profiling of the preoptic area with cross-species cluster comparison, signature scoring, co-expression, differential expression and accessibility analyses, CUT&RUN, gene regulatory network inference, and pharmacological and genetic tests of candidate genes (Supplementary Fig. 2). The first step was to resolve cell-type identity, transcriptional state, and chromatin accessibility within the same cells using single-nucleus multiomic profiling, combining snRNA-seq with snATAC-seq, the latter marking active regulatory elements such as promoters and enhancers. We used zebrafish preoptic area (POA), containing a region homologous to mammalian hypothalamic PVN, from adult females of dGC-OE (bPAC+) and control (*Tg(oxt:EGFP)*^wz01^) fish, with and without LD exposure (Supplementary Fig. 1c, Supplementary Table 1). (*Tg(oxt:EGFP)*^wz01^) fish was used to aid visualization and demarcation of POA. Profiling ∼25,000 nuclei resolved 55 transcriptionally distinct cell clusters spanning six major cell classes: neurons, neuroendocrine neurons, oligodendrocytes (OCs), oligodendrocyte progenitor cells (OPCs), microglia, and other glial populations including astroglia, radial glia, ependymal-like cells (Fig. 1d, Supplementary Fig. 3a, Supplementary Data 8). Neuroendocrine subclusters were identified based on neuropeptide marker expression and are referred to as hypothalamic neuroendocrine neurons (hNENs) here.

The major hNEN populations within the adult zebrafish POA were defined by the expression of canonical neuropeptide and neurotransmitter markers, including *kiss1*, *galn*, *trh*, *sst1.1*, *avp*, *crhb*, *oxt*, and tyrosine hydroxylase (*th, th2*) (Fig. 1e, Supplementary Fig. 3b–d). Weighted Nearest Neighbor (WNN) analysis further resolved these populations into multiple transcriptionally and epigenetically distinct subclusters: two *avp,* three *sst1.1*, two *galn*, two *trh*, three *th* and two *kiss1* clusters. Each is referred to below by short names; full cluster identifiers, marker combinations and abbreviations are given in Supplementary Table 3. Several neuropeptidergic populations comprised multiple molecularly distinct subpopulations, revealing greater heterogeneity within the zebrafish neuroendocrine POA than previously described. Each hNEN subpopulation was characterised by a distinct combination of marker gene expression and chromatin accessibility signatures, generating a cell-type-specific molecular atlas of the adult zebrafish POA neuroendocrine cell diversity (Fig. 1f,g; feature plots of marker-gene expression in Supplementary Data 1 and coverage plots of chromatin accessibility at the marker loci in Supplementary Data 2).

### Acute stress induces immediate-early genes in preoptic cells

To identify hNEN populations that respond to acute stress and to determine how dGC-OE alters this response, we reasoned that HPI-axis-engaged cells should show three complementary features: acute activation by the LD stimulus, a capacity to receive GC signal through receptor expression, and evidence of downstream GR-responsive transcription. We therefore quantified three established molecular signatures, one for each feature: (i) immediate-early genes (IEGs; for example *fosab* and *egr1*; full list in Methods) as markers of recent stimulus-induced transcriptional activation^29, 30^; (ii) expression of glucocorticoid and mineralocorticoid receptors (*nr3c1* (GR) and *nr3c2* (MR), respectively), which couple circulating GC to cell-type-specific transcription^31^; and (iii) *fkbp5*, a canonical GC-responsive gene that reports active GR signalling and provides intracellular negative feedback regulation^32^. IEG induction can follow calcium- and cAMP-dependent signalling without a change in action potential firing^33, 34, 35^; we therefore interpret IEG induction as a marker of transcriptional activation rather than as a direct measure of neuronal firing. Together, these signatures identify cells that are transcriptionally activated, equipped to sense GC and engaged in GR-responsive transcription. They cannot establish whether activation reflects direct GC action on these cells: it may instead be driven by extrahypothalamic GC-responsive inputs, such as limbic and brainstem afferents to the preoptic area^22^, in which case GR or MR expression in these neurons would not be required for the phenotype. This approach therefore identifies candidate hNEN subpopulations that are transcriptionally activated by acute stress and express GC receptors, which we characterise further below.

Signature enrichment was quantified for each hNEN cluster using area under the curve (AUC) analysis^36^ (Fig. 2a,c, Supplementary Fig. 4). The three signatures were not uniformly concordant across populations; for example, clusters 27 and 41 exhibited strong IEG induction despite low GR/MR expression, suggesting GC-independent activation. To identify hNEN populations exhibiting acute stress and GC responsiveness, we intersected the top quantile of clusters across all three signatures (Fig. 2b), revealing four overlapping clusters with elevated IEGs, *nr3c1*(GR)/*nr3c2* (MR), and *fkbp5* signatures: AVP-CRH, AVP, SST-MR, and TRH-1.

**Figure 2.**
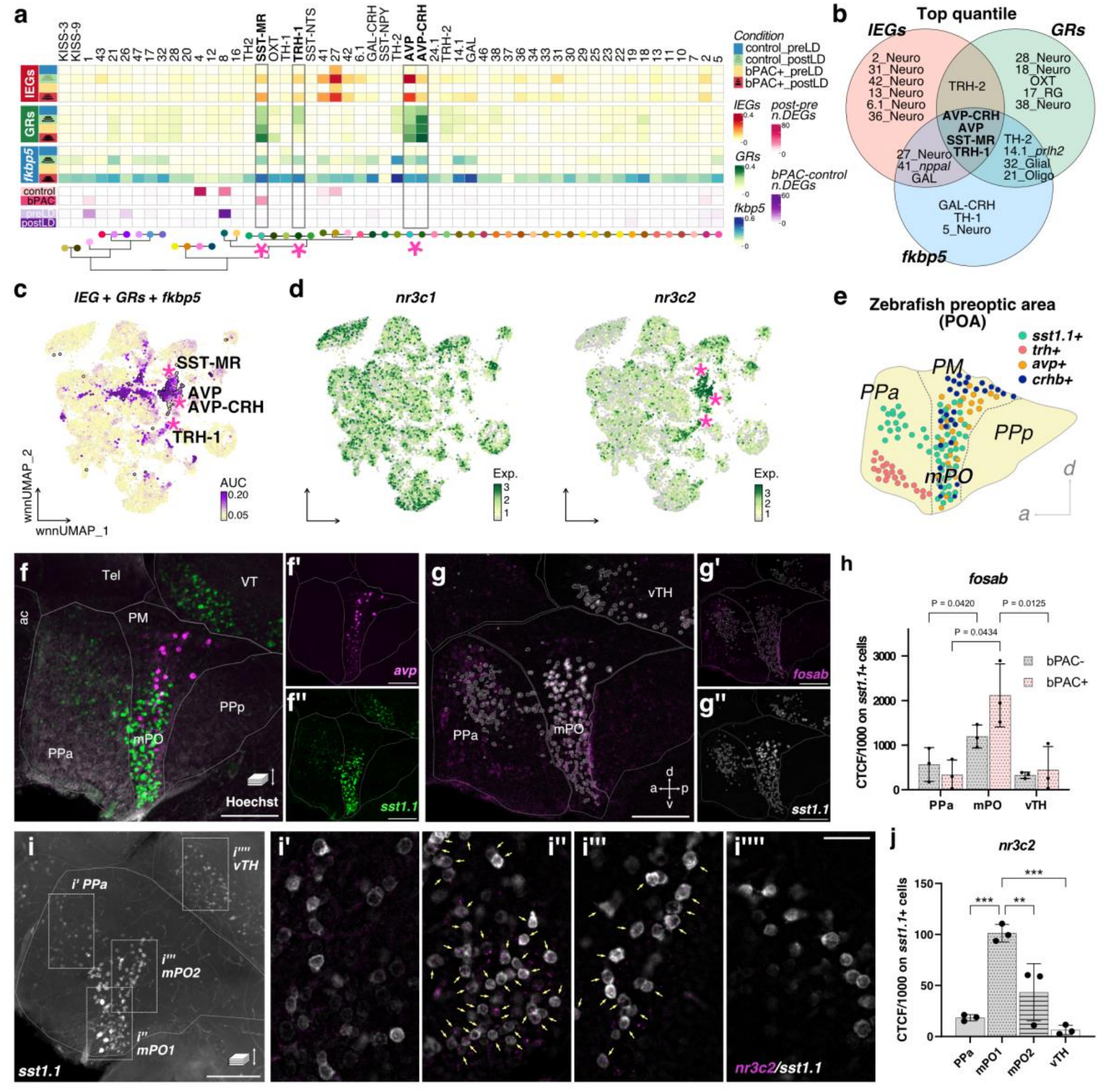
Acute stress induces immediate-early genes in preoptic cells. **a** Heatmap showing changes in average molecular signature scores and the number of differentially expressed genes (DEGs) per cluster and condition, identifying acute stress-responsive hNEN populations. Control: *Tg*(*oxt:EGFP)^wz01^.* Clusters with the highest overall activation across signatures are outlined in black and marked with magenta asterisks. **b** Venn diagram showing overlap among the highest-ranked clusters across IEG, GR, and *fkbp5* signatures, identifying core acute stress-responsive populations sharing these signatures. **c** Molecular signature scores for canonical stress-response programmes across hNEN clusters: a composite AUC score integrating all three signatures (*IEG*, *GRs*, and *fkbp5*). **d** Expression level of *nr3c1*(*GR*) and *nr3c2* (*MR*) embedded in wnnUMAP. **e** Schematic representation of the spatial distribution of selected neuroendocrine cell types within the zebrafish preoptic area. **f** Spatial localisation of the top three most acute stress-responsive hNEN clusters expressing *avp* or *sst1.1* in the preoptic region. **g,h** Among *sst1.1*+ cells, those expressing *fosab* after LD are predominantly localised to the mesopreoptic area (mPO). **h** *fosab* CTCF (arbitrary units) in *sst1.1*+ cells in PPa, mPO and vTH of WT (wild-type) and bPAC+ fish after LD (n = 3 fish per genotype, one value per fish and region); repeated-measures ANOVA with post hoc tests (Supplementary Note 1.4). **i,j** *sst1.1/nr3c2*-high cells are primarily distributed within the ventral and middle mPO. **i** Maximum intensity projection image. **j** *nr3c2* CTCF (arbitrary units) in *sst1.1*+ cells in PPa, mPO1, mPO2 and vTH (n = 3 fish per region; bars, mean; error bars, SD). Cells in mPO1 and mPO2 were quantified from separate stacks. One-way ANOVA with Tukey tests; **P < 0.01, ***P < 0.001 for mPO1 against the other regions (Supplementary Note 1.4). Scale bars represent 100 µm for f, g, i; 25 µm for i’-i’’’’. Anatomical abbreviations: ac, anterior commissure; Tel, telencephalon; vTH, ventral thalamus; PPa, anterior preoptic parvocellular nucleus; PPp, posterior preoptic parvocellular nucleus; PM, preoptic magnocellular nucleus; mPO, mesopreoptic area; mPO1 and mPO2, its ventral and middle parts. Cluster abbreviations are defined in Supplementary Table 3.

Elevated IEG and *fkbp5* signature scores in these clusters were driven primarily by LD-exposed groups (Fig. 2a), whereas GR/MR scores were less affected by LD exposure and reflected high basal expression of *nr3c2* rather than the more broadly expressed *nr3c1* (Fig. 2a,d). Given the high affinity of MR for GCs and its established role in setting stress-responsiveness, enrichment of *nr3c2* suggests that these populations are particularly sensitive to fluctuations in GC tone and may operate near the activation threshold of GR signalling^37^. Among these clusters, SST-MR exhibited the largest number of differentially expressed genes (DEGs) following LD exposure in bPAC+ fish (Fig. 2a). Induction of *fkbp5* was broadly enhanced across hNEN clusters in bPAC+ fish, consistent with our prior whole-brain bulk RNA-seq findings^21^ and indicative of altered GR sensitivity and feedback regulation^38^.

Because single-nucleus profiling dissociates cells from their spatial context, we performed *in situ* hybridisation chain reaction (HCR) to confirm the anatomical localisation of the most acute stress-responsive hNEN clusters within the POA. The majority of *avp+* and *sst1.1+* localised predominantly to a discrete intermediate domain spanning the dorsoventral extent of the POA, whereas *trh*-expressing populations occupied a different anatomical territory (ventral anterior parvocellular preoptic nucleus, PPa) (Fig. 2e, Supplementary Fig. 5). The Adult Zebrafish Brain Atlas^39^ divides this part of the preoptic area into the anterior and posterior parvocellular (PPa, PPp) and magnocellular (PM) nuclei and does not delineate the intermediate domain in which these cells lie, spanning the posterior PPa, the anterior PPp and the PM (Supplementary Fig. 1c). For brevity we refer to this domain as the mesopreoptic area (mPO), using the term operationally: it extends dorsoventrally along the diencephalic ventricle and we delimit it by the co-occurrence of *oxt*+, *avp*+ and *sst1.1*/*nr3c2*-high cells (Fig. 2f, Supplementary Fig. 5). We do not propose it as a new nucleus. Although *sst1.1*+ cells were also present in the PPa and the magnocellular preoptic nucleus (PM), *sst1.1+* cells within the mPO showed significantly stronger *fosab* induction compared to other areas following LD-exposure in bPAC+ fish (Fig. 2g,h, Supplementary Fig. 6). Consistent with their snMultiomic signature, mPO *sst1.1*+ neurons expressed higher levels of *sst1.1* and *nr3c2* than other *sst1.1*+ populations in adjacent preoptic regions, indicating that the cluster SST-MR corresponds to *sst1.1*+ cells residing within the mPO (Fig. 2i,j, Supplementary Fig. 7). These findings identify the mPO as a discrete anatomical locus of dGC-OE-sensitive stress-responsiveness within the POA.

### Developmental GC excess amplifies transcriptional responses in discrete neuroendocrine populations

Having identified the stress-responsive hNEN populations, we asked whether developmental GC overexposure produces differences in chromatin or transcriptional state that are already detectable before the adult challenge (primed) and/or that emerge only after the challenge (latent). We use ‘latent’ operationally: a difference in stress responsiveness that is not detectable in the basal state with the assays used here, but is apparent after challenge. To capture coordinated transcriptional programmes across hNEN populations, we applied weighted gene co-expression network analysis (WGCNA)^40^ to pseudobulk expression profiles generated independently for each condition. Each WGCNA module (co-expression gene set) was assigned to the cell cluster exhibiting the highest average module expression (Supplementary Fig. 8, Supplementary Data 3, 4 and 9). Modules were then consolidated across conditions into 26 aggregated gene sets (AGs). For each cell cluster, genes with a module membership score (kME, module eigengene-based connectivity) above 0.7 were ranked within each module assigned to that cluster; the 50 highest-ranking genes of each such module were retained, and their union formed the cluster’s AG. This was intended to give each cluster a gene set capturing both shared and condition-specific transcriptional programmes. Most modules underlying AG35.0, AG35.1, AG45 and AG27 showed weak to moderate preservation across conditions (Zsummary 2 to 10 in 29 of 39 tests, above 10 in 5 and below 2 in 5; Supplementary Note 2). When a cluster not assigned to a module was removed, 60-100% of that module’s genes were retained, compared with 28-88% when the assigned cluster was removed (Fig. 3a; Supplementary Note 2). Differential expression induced by LD exposure was significantly enriched within AGs associated with three most stress-responsive clusters (Fig. 3a, red asterisks), whereas no significantly enriched AG was identified for TRH-1. Biological functional annotation assigned a different programme to each population: AG35.0 (assigned to AVP-CRH) was enriched for multicellular organismal stress response, AG35.1 (assigned to AVP) for circadian rhythm and synaptic vesicle endocytosis, and AG45 (assigned to SST-MR) for positive regulation of receptor signalling and protein phosphorylation (Supplementary Data 4). These findings suggest that stress-responsive hNEN populations engage distinct transcriptional programmes despite convergent activation by acute stress.

**Figure 3.**
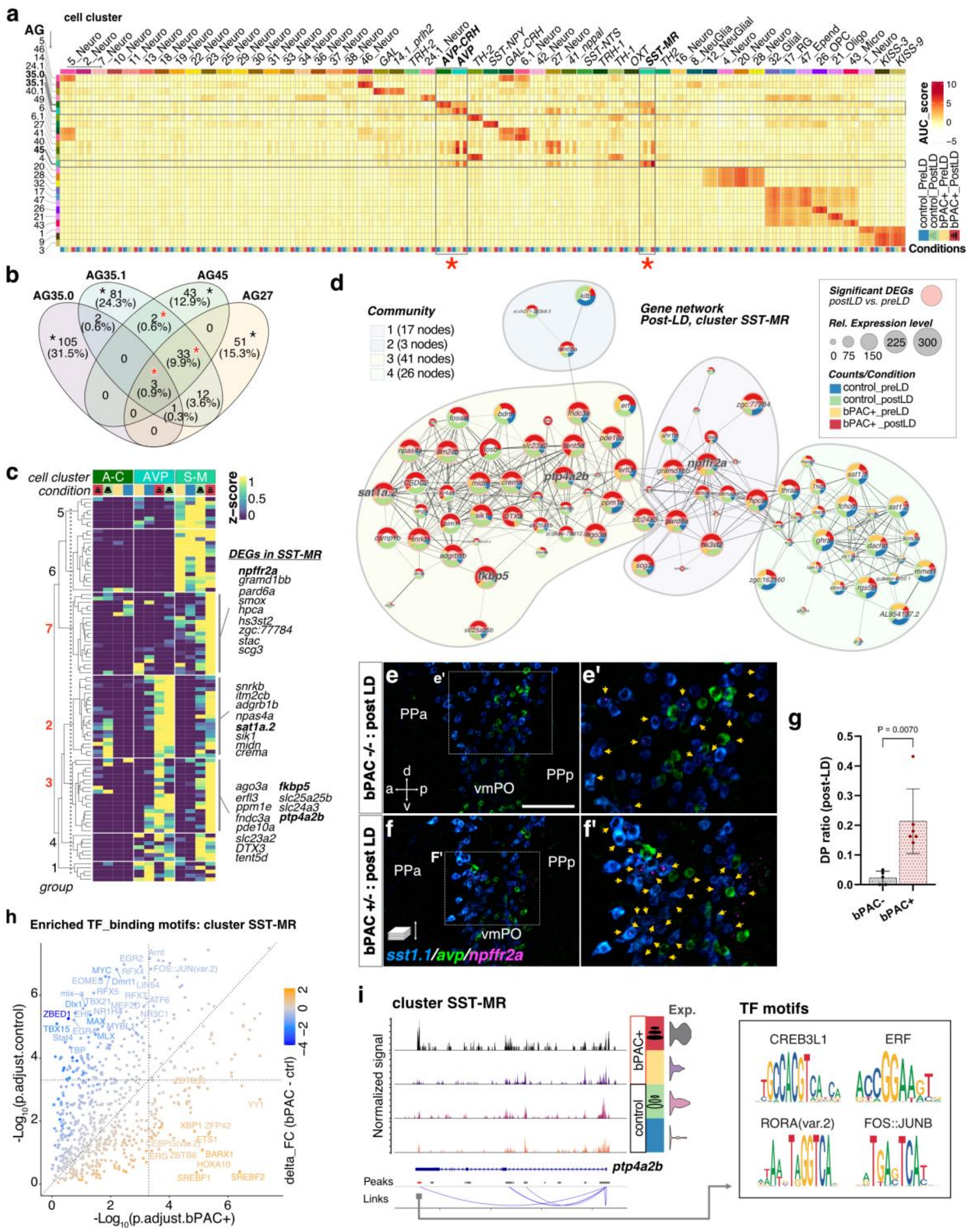
Transcriptional and regulatory landscape of preoptic neuroendocrine cells following developmental glucocorticoid overexposure. **a** Weighted Gene Co-expression Network Analysis (WGCNA) identifies module-level transcriptional programmes across POA cell clusters under four experimental conditions (control vs. bPAC+ × basal vs. acute stress). hNEN clusters exhibiting robust acute stress responsiveness are outlined and marked with red asterisks. b Venn diagram showing overlap of WGCNA module genes among acute stress-responsive hNEN clusters. Core genes shared across clusters are indicated by red asterisks; cluster-specific genes are denoted by black asterisks. c Expression profiles of WGCNA modules for the top three acute stress-responsive hNEN clusters demonstrate selective and stress-dependent transcriptional dysregulation in animals following dGC-OE, suggests latent reconfiguration rather than basal shifts. A-C, AVP-CRH; S-M, SST-MR. d Gene expression correlation network for cluster SST-MR. Differentially expressed genes segregate into distinct communities corresponding to bPAC+-specific (community 1) and acute stress-Dominant (community 3) regulation. Key DEGs are highlighted in bold (*npffr2a*, *ptp4a2b*, *sat1a.2*). **e–g** Experimental validation of selective dysregulation of prioritised DEGs following acute stress in dGC-OE (bPAC+) fish, including *npffr2a*, using in situ HCR; vmPO, ventral mesopreoptic area. **g** Fraction of *sst1.1*+ cells expressing *npffr2a* per fish after LD (bPAC- n = 5, bPAC+ n = 6); Welch’s t test, p = 0.007 (Supplementary Note 1.5). Scale bar represents 50 µm. **h** Enriched transcription factor binding motifs identified within differentially accessible regulatory regions of SST-MR from control and dGC-OE (bPAC+) fish. **i** Differentially accessible regions (DARs) at the 3’ region of *ptp4a2b* (red bar in peaks) show increased accessibility selectively in the bPAC+ post-LD condition, identifying a candidate regulatory element associated with acute stress-dependent dysregulation. Cluster abbreviations are defined in Supplementary Table 3.

To distinguish GC-dependent regulatory programmes from general activity-dependent responses, we included AG27, a module characterised by high IEG expression but low GR/MR signature, as a reference population (Fig. 3b). Genes shared between AG35.1 and AG45 showed substantial overlap with AG27, indicating enrichment for IEGs and activity-dependent transcription factors that is largely independent of GC signalling. Functional enrichment analysis confirmed associations with regulation of cellular process and DNA-binding transcription factor activity (Fig. 3b, Supplementary Data 10). In contrast, cluster-specific genes showed little functional enrichment, with the notable exception of AG45, whose cluster-specific genes were enriched for signalling receptor activity. Thus, stress-responsive hNEN populations share a common activity-dependent core program while retaining population-specific regulatory features.

Differential expression analysis (adjusted *p* < 0.1 and |log2FC| > log2(1.5)) further revealed cell-type- and context-dependent transcriptional responses within AGs (Supplementary Fig. 9, Supplementary Data 11). Within SST-MR, acute stress-responsive DEGs in bPAC+ fish segregated into three major expression groups (Fig. 3c): Group 7 comprised genes selectively induced by LD in bPAC+ animals, whereas Group 2 contained genes robustly induced by LD irrespective of genotype in both AVP and SST-MR. By contrast, Group 3 represented a sensitised transcriptional programme that was preferentially upregulated in both SST-MR and AVP following LD specifically in bPAC+ fish. To further resolve the regulatory architecture underlying this sensitisation, we projected gene co-expression networks derived from post-LD dGC-OE cells onto control clusters. In SST-MR, network topology segregated dGC-OE-specific acute stress-responsive genes (Community 1 including *npffr2a*) from acute stress-dominant responses shared across genotypes (Community 3 including *ptp4a2b, sat1a.2, fkbp5*) (Fig. 3d). Consistent with these predictions, *npffr2a* expression was enriched within the mPO and exhibited stronger acute stress-induced upregulation in dGC-OE fish. The expression of *npffr2a* also localised preferentially to *sst1.1*+ cells rather than *avp*+ cells, suggesting a potential role of Npffr2a as a mediator of developmental GC-dependent sensitisation in the stress-responsive mPO *sst1.1+* population (Fig. 3e,e′,f,f′,g, Supplementary Fig. 10).

We next asked whether transcriptional sensitisation within the most stress-responsive hNEN populations was accompanied by alteration in chromatin accessibility. Differentially accessible regions analysis (DARs: |log2FC| > 1 and p < 0.05, detected in > 20% of cells per cluster) identified regions linked to 138 genes in control fish and 104 genes in bPAC+ fish (Supplementary Data 11). Overlap between genotypes was minimal with only six shared genes (*grin2ab, fndc3ba, whrnb, dnmt3aa, atp2b3b,* and *furinb*), none of which exhibited concordant transcriptional changes. Consistent with extensive regulatory remodelling, transcription factor (TF) motif enrichment within DARs differed markedly between genotypes (Supplementary Fig. 11a), indicating that dGC-OE results in largely distinct repertoires of stress-responsive regulatory elements. Despite this divergence, a subset of motifs including GR and MR binding sites, remained shared between genotypes (Supplementary Fig. 11b, Supplementary Data 11).

Seven acute stress-responsive DEGs (*itm2cb, sik1, tent5d, npas4a, fndc3a, adgrb1b*, and *ptp4a2b*) were linked to acute stress-associated DARs specifically in SST-MR of bPAC+ fish (Supplementary Data 5). A 3’ regulatory region associated with *ptp4a2b* (chr19:35,455,566-35,456,319) exhibited increased accessibility exclusively in the SST-MR cells of bPAC+ fish following LD exposure (Fig. 3i, Supplementary Fig. 11c). This region contains predicted cAMP-response-element (CRE) and AP-1/FOS motifs, consistent with transcription factor landscape enriched in this cluster (Fig. 3h,i, Supplementary Fig. 11d). These findings show that, after LD, SST-MR cells of dGC-OE fish carry a distinct set of accessible regions. Because these regions were identified only after the challenge, we cannot determine whether they were already accessible beforehand.

### Gene regulatory network analysis predicts stress-responsive regulators reprogrammed by developmental GC-overexposure

To predict the regulatory architecture underlying dGC-OE-induced stress hypersensitivity, we inferred transcription factor (TF)-target gene (TG) networks in the three most stress-responsive hNEN clusters (SST-MR, AVP, AVP-CRH) using ANANSE^41^. Hub TFs were identified by ranking network centrality under basal and post-LD conditions in both genotypes^41, 42^ (Fig. 4a). Correlation among hub TF centralities was high under basal conditions but decreased following LD exposure, and this divergence was partitioned by both cell type and genotype (Fig. 4b). Because high centrality correlation reflects a shared regulatory hierarchy, its loss after LD suggests that acute stress engages subtype-specific regulatory configurations rather than a single common transcriptional programme (Fig. 4b). Consistent with this interpretation, differential gene regulatory networks (GRNs) generated by contrasting pre- and post-LD states in each cluster were distinct and revealed preferential enrichment of a subset of IEGs in bPAC+ networks following LD-exposure (Fig. 4c, Supplementary Fig. 12a).

**Figure 4.**
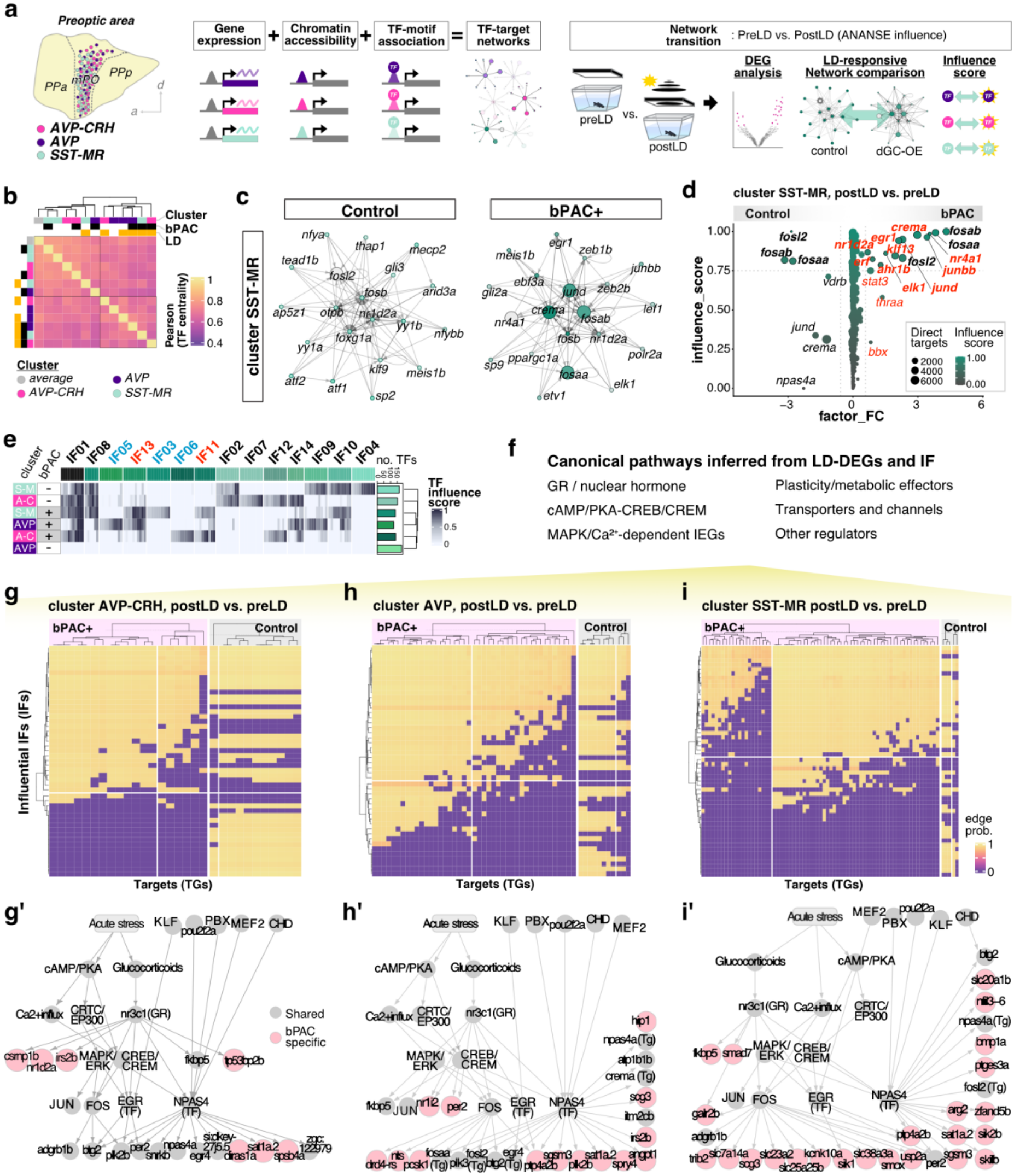
TF-target gene regulatory networks of preoptic neuroendocrine cells after developmental GC overexposure. **a** Schematic overview of ANANSE (ANalysis Algorithm for Networks Specified by Enhancers), used to infer transcription factor (TF)-target gene regulatory networks by integrating chromatin accessibility and gene expression data. **b** Heatmap showing correlation among TF regulatory hubs of the top three acute stress-responsive hNEN clusters. **c,d** Top influential transcription factors (IFs) inferred for the SST-MR regulatory network, revealing differential network architecture between control and dGC-OE groups. Highly ranked IFs are shown in bold; dGC-OE-enriched IFs are highlighted in red. **e** Heatmap summarising co-influential TFs across acute stress-responsive hNEN clusters. Columns represent IFs and rows represent hNEN clusters across experimental conditions. The bar plot next to the heatmap indicates the number of influential TFs per cluster; dGC-OE-enriched and bPAC+-cluster-specific TF groups are highlighted in red and blue, respectively. A-C, AVP-CRH; S-M, SST-MR. **f** List of canonical signalling pathways for heatmaps in panels g–i. **g–i** Heatmaps depict IF-target connectivity (edge probability) for DEGs in both control and dGC-OE groups for AVP-CRH (g), AVP (h), and SST-MR (I). Target genes (TG, DEGs) are shown on the x-axis and influential TFs on the y-axis. After LD, bPAC+ and control animals had 80, 48 and 19 versus 5, 15 and 12 DE genes in SST-MR, AVP and AVP-CRH, including 11, 9 and 4 versus 2, 4 and 3 DE TFs, and a median of 50, 31 and 17 versus 4, 9 and 11 DE targets per TF (Supplementary Note 2). **g′–i′** Schematic summaries highlighting key pathway components within each cell cluster. Nodes specific to dGC-OE conditions are shown in pink; shared nodes between control and dGC-OE are shown in grey. Cluster abbreviations are defined in Supplementary Table 3.

Using the ANANSE influence score^41^ (> 0.8) together with differential expression (|log2FC| > 1), we identified influential factors (IFs) predicted to drive acute stress-responsive regulatory programmes (Fig. 4d, Supplementary Figs. 2 and 12b, Supplementary Data 12). These IFs were dominated by canonical IEGs, including AP-1 family members (*fosaa, fosab, junbb, jund*), growth response mediators (*egr1* and *egr4*), the orphan nuclear receptor (*nr4a1*), and the signal-responsive transcription factors (*crema* and *elk1*). Several non-IEG regulators were also enriched in SST-MR and AVP, including factors implicated in circadian regulation (*nr1d2a*), environmental sensing (*ahr1b*), secretory stress (*creb3l1*), nuclear hormone signalling (*vdrb*), and cellular differentiation (*klf13*). Co-influential factor analysis further resolved the regulatory architecture into IF modules associated with acute stress exposure, genotype, or specific hNEN cell clusters (Fig. 4e, Supplementary Data 13). A global module IF01, composed of canonical IEGs including *fosab, fosb, egr1*, exhibited consistently high influence across genotype and cell populations, suggesting a conserved core stress-response program. In contrast, several modules displayed pronounced genotype- and cell-type-specific enrichment. Within AVP-CRH, IF06 was selectively enriched in bPAC+ fish (e.g. *hlfa, mtf1, rf3*) whereas IF07 was associated with controls (e.g. *znf143b, junba, atf7b*), and IF12 was shared across genotypes (e.g. *meis3, stat5a, nr1d2b*). Similarly, the SST-MR cells exhibited bPAC+ specific (IF03; e.g. *arhgef12b, dlx2a, otpa*), control-enriched (IF04; e.g. *sp2, arida3a, thap1*), and shared (IF10; e.g. *nfybb, foxo3a, rfx5*) modules. The AVP population contained a unique bPAC+ enriched module (IF05; e.g. *mnta, mef2cb, sp3a*), while IF11 (e.g. *creb1b, hesz1, foxk1*) and IF13 (e.g. *klf13, crema, ebf3a*) were broadly enriched across bPAC+ clusters (Fig. 4e, Supplementary Fig. 13). These results suggest that acute stress engages a shared IEG-based regulatory core across all subtypes, onto which dGC-OE superimposes additional cluster- and genotype-specific regulatory architecture.

Inferred TF-DEG influence networks predicted that acute stress recruits a conserved regulatory architecture across the three most stress-responsive hNEN populations (Fig. 4f–i, Supplementary Fig. 14). Among the regulators predicted to control a shared set of IEGs (*npas4a*, *fosaa, fosab, fosb, fosl2, egr1, egr4, nr4a1, jund)* were GR (*nr3c1*), cAMP response element-binding protein (CREB) and cAMP-responsive element modulator (CREM) family factors and co-activators (*creb1a, creb1b, crebbpa, crebbpb, creb5b, crema, crtc1a, crtc3, ep300a, ep300b*). These IEG-centred networks were linked to downstream effectors involved in GR feedback (*fkbp5*)^32^, circadian regulation (*per2, nr1d2a*)^43^, synaptic plasticity (*btg2, plk2b, plk3, sgsm3*)^34^, and stress-associated metabolic processes (*sat1a.2, arg2, smox, csrnp1b*, and multiple solute carrier genes)^35, 44^ (Fig. 4f–i, Supplementary Data 14). Because ANANSE predicts only TF-target interactions, upstream signalling steps cannot be inferred from these networks; the induction of IEGs by membrane-associated, cAMP- and Ca²⁺-dependent signalling is instead drawn from prior work^33, 34, 35^. The networks are consistent with a model in which rapid signalling after acute stress (receptor activation, depolarisation and calcium influx) is converted into coordinated transcriptional responses through a conserved IEG-centred regulatory hub.

We next compared the predicted acute stress-responsive TF-target networks between genotypes (Fig. 4g–i; Supplementary Note 2). Because these networks are inferred, the measures below describe predicted regulatory architecture, rather than measured interactions. After LD, bPAC+ animals had more differentially expressed (DE) genes and TFs than controls in both SST-MR (80 versus 5 genes; 11 versus 2 TFs) and AVP (48 versus 15; 9 versus 4). In bPAC+ networks, each TF also regulated more DE targets (median 50 versus 4 in SST-MR and 31 versus 9 in AVP), and 100% (SST-MR) and 73% (AVP) of the control DE targets were retained. The bPAC+ networks therefore contained more TF-target pairs (1,778 versus 164 in SST-MR and 1,167 versus 329 in AVP) but were slightly less dense (density 0.46 versus 0.61 and 0.59 versus 0.65). In AVP-CRH, these differences were weaker (19 versus 12 DE genes, 4 versus 3 DE TFs, median 17 versus 11 targets per TF; Supplementary Note 2.2). Here, control and bPAC+ networks shared the same IEG targets (*npas4a, egr1, egr4, btg2, plk2b*), and the bPAC+ network additionally expanded GR-dependent outputs linked to circadian and metabolic regulation (*nr1d2a, csrnp1b, irs2b, tp53bp2b*) (Fig. 4g,g′). Similarly, in AVP, a relatively restricted CREB-FOS/EGR module in controls expanded into a more extensive GR/CREB-NPAS4 network incorporating additional GR-responsive targets (*fkbp5, per2, nr1i2*) alongside broader synaptic and metabolic effectors (*plk2b, sat1a.2, smad7, spry4, sgsm3*) (Fig. 4h,h′). In SST-MR, expanded outputs (Fig. 4i,i′) included genes associated with GR feedback (*fkbp5*), polyamine and arginine metabolism (*smox, sat1a.2, arg2, ptges3a, csrnp1b*), neuromodulatory signalling (*galr2b*), and membrane transporters (*slc20a1b, slc25a25b, slc38a3a, slc7a14a, kcnk10a*). In SST-MR and AVP, more IEGs were predicted targets in bPAC+ than in control networks (10 versus 3 and 9 versus 5), but the fraction of TFs linked to each IEG was similar between genotypes (interaction score, 0.54 versus 0.57 in SST-MR and 0.70 versus 0.71 in AVP; Supplementary Note 2.4). Thus, bPAC+ networks reach more IEGs without concentrating more regulators on each. Consistent with this network expansion, a subset of IEGs (*fosaa, fosab, fosb, itm2cb, egr1, fosl2*) exhibited increased chromatin accessibility following LD exposure, most prominently in the AVP and SST-MR populations of bPAC+ fish. These regions encompassed 23 significant DARs (Supplementary Data 5 and 11) enriched for SRF, CREB, FOS, JUN, ATF3, Sox11, HNF1 binding motifs (Supplementary Fig. 11e). These predicted networks suggest that, in SST-MR and AVP neurons, dGC-OE recruits additional IEGs into the stress-responsive network and expands GR- and CREB-dependent effector branches.

To ask whether genotype differences were also detectable in a different data modality, we profiled H3K4me1, which marks enhancers regardless of activity, and H3K27ac, which marks active enhancers and promoters, by CUT&RUN in bulk mPO from bPAC- and bPAC+ fish before and after LD (Supplementary Fig. 15a, Supplementary Data 15). Of the accessible regions in SST-MR, AVP and AVP-CRH, 90.5%, 91.2% and 91.9%, respectively, carried an H3K4me1 or H3K27ac peak (Supplementary Fig. 15b). Before LD, the genotypes differed at only 149 of 129,669 H3K4me1 peaks (0.11%) and 69 of 83,082 H3K27ac peaks (0.08%). LD altered seven H3K4me1 peaks in bPAC- fish and none in bPAC+ fish, and a single H3K27ac peak in bPAC+ fish (Supplementary Fig. 15c). At the targets of the bPAC+-specific networks, signal was 1.4% to 3.4% higher in bPAC+ fish, but no gene set reached significance after false discovery rate correction (smallest q = 0.16; Supplementary Fig. 15d). At the single-gene level, *fkbp5* stood out: 8 of the 10 H3K27ac peaks within 20 kb of the gene were higher in bPAC+ fish before LD (mean log2 fold change +0.46, in the top 0.1% of genes with a similar number of peaks), even though *fkbp5* expression did not differ between genotypes at this time point (Supplementary Fig. 15e). This is priming in the sense defined above, at a single, broadly induced GR target. With bulk tissue and two replicates per group, CUT&RUN can neither confirm nor exclude the cluster-specific, LD-dependent networks (Supplementary Note 3). We therefore tested prioritised network components directly, as described below.

### Candidate effectors modulate the cortisol response

For functional studies, candidates were prioritised by four criteria applied in sequence (Fig. 5a): (i) genotype-specific expression, (ii) magnitude of acute stress-induced upregulation, (iii) position in the inferred signalling hierarchy (receptor, transducer or effector) and (iv) pharmacological tractability (a commercially available ligand with published *in vivo* use). Of the 80 genes induced by LD in SST-MR of bPAC+ fish, 51 met criteria (i) and (ii), 24 of these are nodes of the co-expression network, 16 of them have an assigned position (iii) and 7 are tractable (iv) (Supplementary Note 4, Supplementary Data 16, Supplementary Fig. 2). From these seven we chose three that span different levels of the regulatory cascade: Npffr2 (neuropeptide FF receptor 2; receptor), Ptp4a2 (protein tyrosine phosphatase 4A2; transducer) and Sat1 (spermidine/spermine N1-acetyltransferase 1; effector). Npffr links neuropeptide and GPCR signalling to MAPK pathways^45^, Ptp4a2 (PRL-2) regulates kinase signalling and cellular remodeling^46^, and Sat1 couples neuronal activity to polyamine metabolism, cellular excitability and chromatin regulation under stress^47, 48^. The three ranked 19, 23 and 31 of 80 by acute stress-induced fold change, and only indirect modulators (e.g. ginkgolide B) were available for Sat1: their selection therefore also reflected pathway coverage, not fold change alone (Supplementary Note 4). qPCR using bulk POA tissue (Supplementary Fig. 16) showed higher *npffr2a* expression in bPAC+ fish after LD (two-way ANOVA, dGC-OE × LD), whereas *ptp4a2b* and *sat1a.2*, which changed in the same direction, did not reach significance in this analysis (Supplementary Note 1.6). However, bulk tissue analysis can neither confirm nor exclude induction within SST-MR.

**Figure 5.**
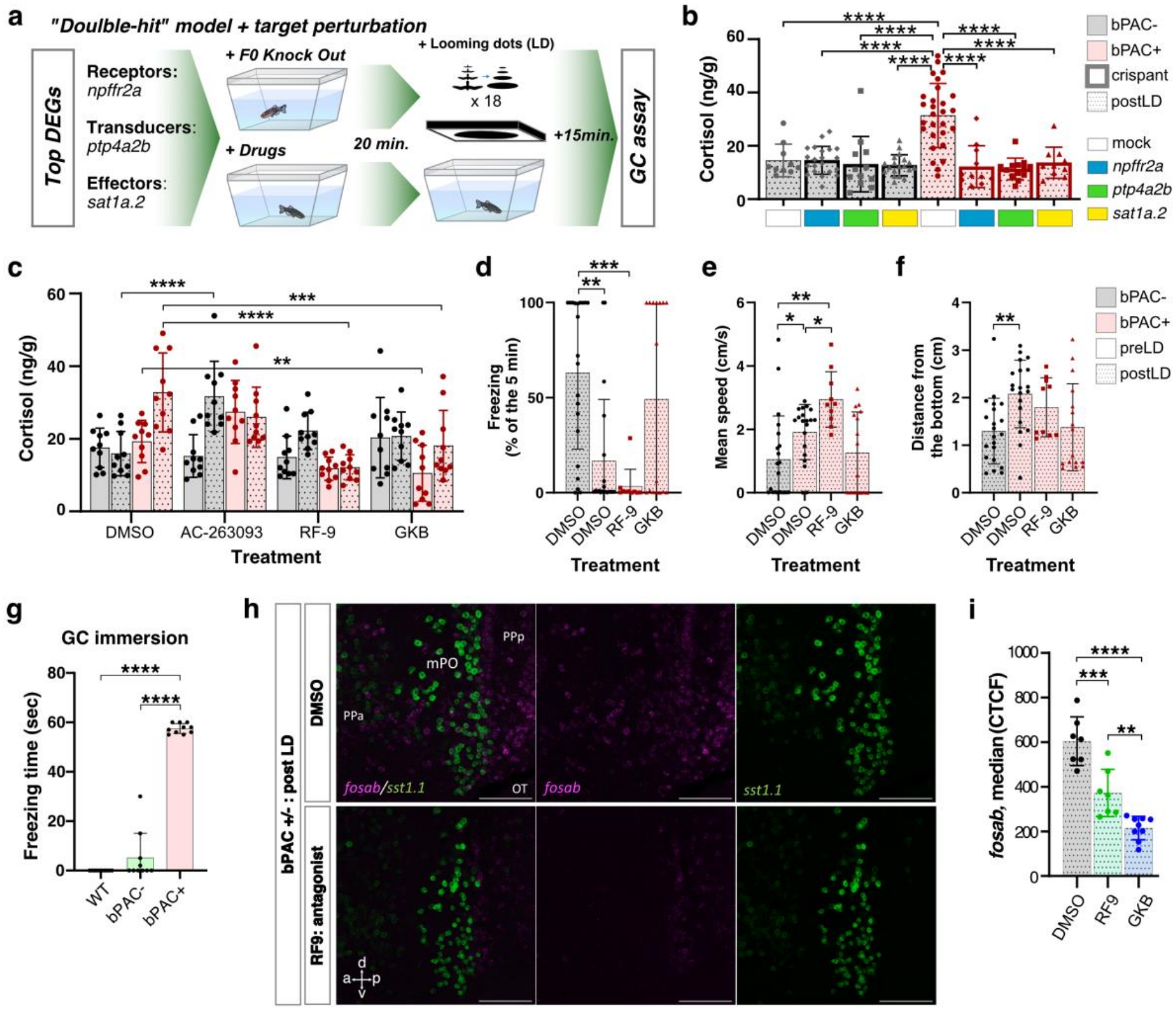
Pharmacological and genetic manipulation of prioritised candidates attenuates or mimics the exaggerated glucocorticoid response following developmental GC overexposure. **a** Workflow: adult control and dGC-OE fish are treated for 20 min with agonists or antagonists before looming-dot (LD) stress, or carry F0 disruptions of candidate genes. b Whole-body cortisol 15 min after LD in bPAC- and bPAC+ females of about 4 months, mock-injected or with F0 disruption of *npffr2a*, *ptp4a2b* or *sat1a.2*; only fish identified as edited are shown for the disruptions. c–f 20-min immersion in DMSO (vehicle), AC-263093 (AC; NPFFR2 agonist, 6.25 μM), ginkgolide B (GKB; SAT1 antagonist, 58.9 μM) or RF-9 (NPFFR antagonist, 60 nM). c Whole-body cortisol: AC-263093 amplifies the LD-evoked response of control but not bPAC+ fish, RF-9 attenuates the exaggerated bPAC+ response, and GKB lowers bPAC+ cortisol similarly before and after LD. d–f Freezing (d), mean speed (e) and distance from the bottom on the 500 ml scale (f) in the 5 min after LD; other groups in Supplementary Fig. 17j–l, representative tracks in Supplementary Fig. 17c, all values in Supplementary Data 18. g Freezing time 4 to 5 min after the onset of hydrocortisone immersion (wild-type, bPAC- and bPAC+ fish). h,i *fosab* in sst1.1+ cells of the mesopreoptic area (mPO) of bPAC+ fish after LD and treatment with RF-9 or GKB; i *fosab* CTCF (arbitrary units), one value per fish. Dots, individual animals; bars and error bars, mean and SD. Sample sizes and tests: b, n = 10 to 28 per group, two-way ANOVA with Tukey-Kramer tests (Supplementary Note 1.11); c, n = 10 per group, three-way ANOVA with Dunnett comparisons with vehicle (Supplementary Note 1.12); d–f, n = 21, 20, 10 and 16 fish, rank-sum permutation tests with Holm adjustment (Supplementary Note 5); g, n = 10 per group, one-way ANOVA with Tukey tests (Supplementary Note 1.7); i, n = 7, 7 and 9 fish, one-way ANOVA with Tukey and Dunnett tests (Supplementary Note 1.8). *P < 0.05, **P < 0.01, ***P < 0.001, ****P < 0.0001. Scale bar (h), 50 μm.

We first disrupted *npffr2a*, *ptp4a2b* and *sat1a.2* in F0 crispants of bPAC+ and bPAC- fish and measured whole-body cortisol of the adults (approximately 4 months old) 15 min after LD (Fig. 5b; Supplementary Note 1.11). Edited animals were identified by high-resolution melting (HRM) analysis (editing efficiency 50% to 59%; Supplementary Table 4). Mock-injected bPAC+ fish had 2.2-fold the cortisol of mock-injected bPAC- fish (95% CI 1.3 to 3.6), comparable to vehicle-treated fish in Fig. 5c (2.1-fold), and the effect of the gene disruptions depended on the genotype. Disruption of *npffr2a*, *ptp4a2b* or *sat1a.2* lowered the post-LD cortisol of bPAC+ fish to 0.37-, 0.37- and 0.44-fold that of mock-injected bPAC+ fish (95% CI 0.22 to 0.64, 0.22 to 0.60 and 0.26 to 0.73), to levels that did not differ significantly from those of mock-injected bPAC- fish. The same disruptions did not change the cortisol of bPAC- fish (1.00- and 0.83-fold for *npffr2a* and *ptp4a2b*, relative to mock-injected bPAC- fish). Although confidence intervals on the ratios of the bPAC+ crispant groups to mock-injected bPAC- fish are wide and residual elevation cannot be excluded, these results are consistent with a functional contribution of each of the three genes to the elevated post-LD cortisol of bPAC+ fish.

Because F0 crispants are mosaic and the disruption is systemic, we tested the candidates pharmacologically. Cortisol was measured in a complete factorial of genotype, LD exposure and treatment (n = 10 per group). In vehicle-treated fish, LD raised mean cortisol from 18.8 to 31.9 ng/g in bPAC+ fish but not in bPAC- fish (17.1 and 15.4 ng/g), and treatment effects differed between genotypes (Supplementary Note 1.12). Inhibition of Npffr signalling with RF-9^49^ lowered the post-LD cortisol of bPAC+ fish to 0.37-fold that of vehicle-treated fish and the pre-LD cortisol to 0.62-fold. Conversely, the Npffr2 agonist AC-263093^50, 51^ raised the post-LD cortisol of bPAC- fish 2.0-fold without altering pre-LD cortisol (0.87-fold), and did not further raise the response of bPAC+ fish (0.80-fold). Together these opposing effects indicate that pharmacological manipulation of Npffr2 signalling can ameliorate the elevated endocrine response in dGC-OE animals (Fig. 5c).

Ginkgolide B (GKB), which inhibits Sat1 and *tspo* transcription^52^, lowered cortisol in bPAC+ fish to 0.48-fold of vehicle before LD and 0.54-fold after LD, and did not significantly alter cortisol in bPAC- fish (1.1-fold before and 1.3-fold after LD) (Fig. 5c). This occurred without detectable change in interrenal *tspo* expression (Supplementary Fig. 17a), arguing against the Tspo-mediated suppression of steroidogenesis reported under prolonged GKB exposure^52^. GKB is, however, also a potent antagonist of the platelet-activating factor receptor^53^ and has been reported to antagonise glycine and GABA-A receptors^54^, so the effect cannot be attributed to Sat1 inhibition alone (Supplementary Table 5). Neither *ptafr* (PAF receptor gene) nor *sat1a.2* paralogue *sat1a.1* was appreciably expressed in the POA. Lastly, salirasib, a Ras inhibitor^55^ also reported to inhibit the PRL (PTP4A) family of phosphatases, including Ptp4a2^56^, did not lower the cortisol in bPAC+ fish (0.97-fold that of DMSO-treated bPAC+ fish, 95% CI 0.65 to 1.45; Supplementary Fig. 17b; Supplementary Note 1.9). However, because off-target actions and suboptimal dosing cannot be ruled out, these results neither support nor argue against a contribution of Ptp4a2 or Ras signalling.

Next, we tested the effect of pharmacological manipulations on stress-induced behaviour. Under control conditions (DMSO), LD exposure elicited freezing in bPAC- siblings (median 72% of the 5 min after LD; 13 of 21 fish froze for at least half of the period), while bPAC+ fish did not freeze (median 0.7%; 3 of 20). After LD they also moved more and stayed higher in the water column. Freezing is a naturalistic defensive response under threat, and this result indicates that bPAC+ fish fail to engage this defence despite producing a larger cortisol response than their siblings (Fig. 5d–f, Supplementary Fig. 17c; Supplementary Note 5, Supplementary Data 6 and 17). Before LD, swimming did not differ between genotypes, and during the looming stimulus bPAC+ and control fish showed similar escape-like bursts and descent, whereas after LD only control fish froze (Fig. 5d; Supplementary Note 5); bPAC+ fish therefore detected the stimulus but did not enter the post-stimulus freezing state. Neither RF-9 in bPAC+ fish nor AC-263093 in bPAC- fish altered LD-evoked freezing (Fig. 5d; Supplementary Note 5), indicating that Npffr modulation affects the endocrine but not the behavioural response. Freezing after LD increased in 12 of 16 GKB-treated bPAC+ fish but varied widely and did not differ significantly from DMSO-treated bPAC+ fish (Fig. 5d; Supplementary Note 5).

To distinguish an impaired behavioural response to cortisol itself from altered upstream pathways regulating responses to LD, we assessed behaviour after hydrocortisone treatment in the absence of an LD stimulus. bPAC+ fish froze 52 s longer than bPAC- siblings (95% CI 46 to 59 s) and 58 s longer than wild-type controls in the fifth minute of hydrocortisone exposure, whereas bPAC- and wild-type fish did not differ from each other (Fig. 5g; Supplementary Note 1.7, Supplementary Data 17). The behavioural pathway downstream of cortisol signalling is therefore intact in bPAC+ fish and even heightened. Impaired cortisol responsiveness thus does not explain the absence of LD-evoked freezing.

Both RF-9 and GKB lowered *fosab* induction in mPO *sst1.1*+ cells of bPAC+ fish after LD, to 0.60-fold (95% CI 0.44 to 0.83) and 0.35-fold (0.26 to 0.47) of DMSO. Therefore, modulation of Npffr and Sat1 signalling changes stress-induced *fosab* expression in these dGC-OE-sensitive cells (Fig. 5h,i).

## Discussion

Exposure to excess glucocorticoids (GC) during development increases vulnerability to stress-related disorders later in life, yet the cellular mechanisms underlying this lasting susceptibility remain poorly understood. Here we identify specific neuroendocrine cell populations in the adult zebrafish preoptic area that retain a latent imprint of transient developmental GC overexposure (dGC-OE). Three populations, AVP-CRH, AVP and SST-MR, are recruited during acute stress and show enrichment of the mineralocorticoid receptor, with SST-MR localised to the mesopreoptic area (mPO). Despite showing little change in their basal transcription and enhancer marks, apart from H3K27ac at the GC target gene *fkbp5*, these populations mount an amplified response to acute stress. Network inference further predicts that this response involves a broader repertoire of transcriptional regulators and immediate early genes, particularly in SST-MR and AVP cells. This latent state can be functionally targeted. Disruption of three candidate effectors identified in SST-MR cells, *npffr2a*, *ptp4a2b* or *sat1a.2*, selectively reduced the post-stress cortisol levels of bPAC+ fish without affecting bPAC- controls. Consistent with these findings, pharmacological inhibition of Npffr signalling or treatment with ginkgolide B, which inhibits Sat1, reduced both cortisol responses and stress-induced *fosab* expression in mPO *sst1.1*+ cells of bPAC+ fish, whereas activation of Npffr2 increased cortisol in bPAC- fish. These interventions altered the endocrine response but did not restore LD-evoked freezing in bPAC+ fish. Together, our findings reveal that transient GC exposure during development leaves a lasting latent state in specific neuroendocrine populations, which is unmasked by stress and remains amenable to intervention in adulthood.

Our study has several limitations. The multiome data come from one pooled library per condition (12 fish). We therefore treat the network and module results as hypotheses and tested the major findings in independent animals (n = 6 to 28 per group in endocrine, behavioural and pharmacological experiments). Whether the genotype differences are primed before LD remains open: basal accessibility could be compared only within single clusters (57 and 69 nuclei in SST-MR), and CUT&RUN was possible only on bulk mPO tissue, in which a difference confined to these small populations would be diluted. Predicted TF-target relationships may reflect co-expression rather than direct binding^42, 57^. ANANSE incorporates motif accessibility, and CUT&RUN showed that most cluster-accessible regions carry enhancer marks, but cell-type-resolved histone-modification or TF-binding profiles^58^, which require suitable reporter lines and validated antibodies, are still lacking. A sex difference in the effect of dGC-OE is neither shown nor excluded (Supplementary Note 1); it could arise during gonad differentiation, when cortisol of bPAC+ animals is still elevated^21, 59^, or through ovarian steroids in adulthood^60^. Because F0 disruption is systemic, whether candidate regulators are required in the stress-responsive cells in which its expression rises remains to be tested.

A defining feature of the most stress-responsive hNEN clusters identified here, AVP-CRH, AVP and SST-MR, is their high expression of *nr3c2* (MR) (Fig. 2a,d, Supplementary Fig. 4b). As a high-affinity GC receptor, MR is substantially occupied under basal conditions and is thought to stabilise neuronal excitability while limiting GR engagement until cortisol rises above basal levels^61^. This may be particularly relevant in zebrafish, which lack aldosterone synthase and in which cortisol is the principal ligand for both receptors^62^. Together, these observations raise the possibility that initial stage of preoptic stress processing is organised around MR-enriched neuroendocrine cells. In these populations, dGC-OE altered the response to stress rather than the resting state: we detected no substantial change in basal transcription. The larger but not denser bPAC+ networks are consistent with broader propagation of stress-evoked signals through an enlarged rather than a more interconnected network, and the increased accessibility of IEG loci after LD is compatible with a lower threshold for TF recruitment.

If this organisation is conserved, these populations should have counterparts in the mammalian hypothalamus. We therefore compared the 54 zebrafish clusters containing at least 30 nuclei with a single-nucleus atlas of the human hypothalamus^63^ (MetaNeighbor; Methods; Supplementary Data 7). The zebrafish OXT and AVP clusters matched human clusters expressing the same peptides (C4-313 and C4-312), in all robustness analyses. AVP-CRH and TRH-1 matched AVP/CRH- and TRH-expressing clusters of the glutamatergic families, but not consistently to a single subcluster. SST-MR shared its top markers (*SST*, *OTP*, *SIM1*, *GHSR*, *GHR*) with C4-283 but matched it only modestly across the transcriptome-wide variable genes (Supplementary Fig. 18, Supplementary Data 19), so its human counterpart remains tentative.

Irrespective of its human counterpart, SST-MR is of particular interest because of its peptidergic identity. Somatostatin inhibits the HPA axis^23, 64^, and a subset of hypothalamic SST+ neurons is GABAergic^63^. However, *gad1* and *slc32a1* were detected in fewer SST-MR nuclei than in the other clusters, which is compatible with modulation of neuroendocrine output through peptidergic rather than fast GABAergic signalling, although low detection in single-nucleus data does not establish absence. dGC-OE could weaken an inhibitory influence of these cells on neurosecretory output or increase their capacity to drive stress-responsive signalling through other effectors. Neither model was tested here.

Of the three candidate effectors, Npffr2 and Sat1, which we tested both by F0 gene disruption and pharmacologically, have previously been implicated in stress regulation. In mice, NPFFR2 over-expression promotes HPA-axis hyperactivity and depression- and anxiety-like behaviours^65^, while the NPFFR2 agonist AC-263093 dose-dependently elevates corticosterone, an effect reversed by the antagonist RF-9^66^. These findings are consistent with the bidirectional regulation of cortisol responses observed in our zebrafish model. Notably, hypothalamic NPFFR2 expression is also responsive to early-life experience^67^.

Sat1 provides a complementary link between stress signalling and neuronal function. As a rate-limiting enzyme of polyamine catabolism, Sat1 contributes to the regulation of polyamines, which are involved in stress responses in the brain^47, 68^ and modulate neuronal excitability^69^. Moreover, reduced SAT1 expression has been reported in post-mortem brain tissues from individuals with depression who died by suicide^48^, while decreased spermidine levels have been associated with acute stress and depression^70^. Together, these findings support the involvement of Npffr2 and Sat1 in stress regulation. Our study extends this evidence by identifying both as functional contributors to the heightened endocrine stress response following developmental GC overexposure, thereby linking these stress-regulatory pathways to the lasting consequences of early-life endocrine perturbation.

The pharmacological findings warrant some caution. RF-9 is also a KISS1R agonist^71, 72^. However, *kiss1ra* is rarely expressed in the *npffr2a*-expressing SST-MR (Supplementary Fig. 19), and KISS1R signalling through PKC^73^ would be expected to increase cortisol, whereas RF-9 lowered it. Furthermore, potential genotype-dependent differences in brain drug accessibility^21, 74^ were not assessed and may have influenced the pharmacological response. Importantly, F0 disruption is independent of drug accessibility, providing complementary evidence for the involvement of these pathways. Thus, the absence of an effect of salirasib does not exclude a role for Ptp4a2b in the altered stress response.

The pharmacology reported here is a starting point and not a therapeutic lead. None of the compounds used is approved for such use. RF-9 and AC-263093 are research tools without registered clinical trials, and salirasib, which has been tested in phase 1 and 2 oncology trials (NCT00867230, NCT00531401), is not approved. Ginkgolides are used clinically in China as a mixture for ischemic stroke (NCT01958957), and ginkgolide B alone has been tested only in a phase 1 study in healthy volunteers (NCT07457008); its mechanism in our model is unresolved (Supplementary Table 5). Next steps are to test whether NPFFR2- and SAT1-pathway markers differ in children exposed to antenatal corticosteroids, whose HPA-axis reactivity is increased^9, 10^, and to test brain-penetrant, receptor-selective NPFFR2 antagonists in mammalian models of developmental GC exposure.

Beyond the stress-responsive populations characterised here, the dataset also contains neuroendocrine populations that were less responsive to LD and may contribute to parallel arms of the stress response (DEG and DAR summaries in Supplementary Data 20). The *galn*+ clusters GAL-CRH and GAL are candidates because galanin neurons have defined roles in zebrafish, for example in sleep homeostasis^75^, stress regulation^76^, and GAL-CRH co-expresses *crhb*; *fkbp5* was induced by LD in bPAC+ fish in both clusters. TRH-1 met all three screening criteria but had no DEG, with 21 to 57 nuclei per library. Because thyrotropin-releasing hormone neurons of the paraventricular nucleus are regulated by adrenal status in parallel with CRH^77^, it may couple the stress axis to the thyroid axis. Among the *th*+ and *kiss1+* clusters, only TH-2 and TH2 had an acute stress-responsive DEG (*fkbp5* in bPAC+ fish, *cort* in control fish; Supplementary Table 6). None of these populations were tested functionally, and we regard them as candidates for parallel pathways rather than demonstrated ones.

Neuroendocrine cells have received comparatively little attention as a site of developmental stress programming. Previous studies have largely focused on lasting adaptations in distributed limbic and reward circuits, including maternal care-dependent methylation of the hippocampal *Nr3c1* promoter^78^, OTX2-mediated priming in ventral tegmental area dopamine neurons^79, 80^, H3K79me2 enrichment in nucleus accumbens D2 medium spiny neurons^81^ and changes in chromatin accessibility in the nucleus accumbens that predict transcriptional responses to adult stress^82^. Our findings extend this framework by identifying preoptic neuroendocrine populations as an additional site of developmental programming, revealing that early-life GC exposure can shape the long-term stress responsiveness of these populations.

A shared feature of the stress-responsive neuroendocrine populations identified here is their heightened activity-dependent transcriptional response, suggesting that developmental GC overexposure alters a broader neuroendocrine network rather than a single cell population. We therefore propose that dGC-OE raises the responsiveness, or gain, of a distributed network of hNEN populations (Supplementary Fig. 20), providing a potential explanation for the exaggerated endocrine stress response. However, the absence of LD-evoked freezing despite elevated cortisol suggests that the behavioural phenotype involves additional circuits beyond this neuroendocrine network. By identifying the neuroendocrine cell populations and predicted regulatory networks underlying the long-term effects of developmental GC overexposure, our study provides a testable framework for understanding how early-life endocrine experience shapes adult stress responses. Our findings suggest that developmental GC excess leaves a lasting imprint that is largely undetectable at baseline but becomes apparent upon stress exposure. Although basal transcription and the enhancer-associated histone marks H3K4me1 and H3K27ac were largely unchanged, our chromatin analyses were performed on bulk mPO tissue and may therefore have missed cell-type-specific alterations. Other chromatin features, including repressive histone modifications, DNA methylation and transcription factor binding, may also contribute to this latent state. Our findings also highlight the need to examine responses to stress, rather than baseline conditions, to uncover the lasting consequences of early-life GC exposure. Whether similar mechanisms operate in mammals remains an important question. The neuroendocrine populations predicted regulatory hubs and candidate effectors identified here provide a foundation for investigating the cellular mechanisms through which early-life endocrine experience shapes long-term stress vulnerability across species.

## Methods

### Ethics statement

All animal procedures were carried out in compliance with the ethical guidelines of the national animal welfare law and approved by relevant authorities (UK Home Office PPL number PEF291C4D and PP6680126).

### Animal maintenance

Fish were kept at 28°C on a 12:12 h light/dark cycle and housed at a maximum density of 5 fish/L. Experiments were conducted using 6-13 months-old females, for which males of 13 months were also used for cortisol quantification. Transgenic zebrafish lines were maintained by outcrossing to wild-type (TU strain) or *Tg(oxt:EGFP)^wz01^* fish, which allowed transgene-negative sibling controls to be obtained within each clutch. F0 crispants and their controls were female and approximately 4 months old at the cortisol measurement.

### Developmental glucocorticoid overexposure (dGC-OE)

To model the effects of developmental glucocorticoid overexposure, we used a transgenic zebrafish line (*Tg(star:bPAC-2A-tdTomato)^uex300^*) in which *Beggiatoa* photoactivated adenylyl cyclase (bPAC) is selectively expressed in steroidogenic interrenal cells^83^. Under standard ambient light conditions, bPAC activity elevates endogenous cortisol during the light phase throughout larval and early juvenile development. The increase relative to controls is largest at larval stages and declines gradually, reaching basal values comparable to wild-type or *Tg(oxt:EGFP)^wz01^* controls by approximately three months post-fertilisation^21^. Transgene-positive fish (bPAC+) were compared with transgene-negative siblings (bPAC-), which share parental-generation glucocorticoid exposure, as well as with *Tg(oxt:EGFP)^wz0^*^1^ fish. For confocal imaging analyses, bPAC+ fish and bPAC- siblings were obtained by outcrossing *Tg(star:bPAC-2A-tdTomato)^uex300^* and wild-type fish, so that oxt:EGFP fluorescence would not overlap with the Alexa Fluor 488 HCR signal.

### Acute stress induction by a predator-like looming dot

Acute stress was induced using a standardised looming-dot assay^84^, in which an expanding black circle simulates an object approaching on a collision course. Individual adult zebrafish were transferred to a small behavioural arena (16.9-18.7 cm × 8.7 cm × 10 cm) containing 500 mL of system water and positioned beneath a 7-inch display (15.4 × 8.6 cm) controlled by a Raspberry Pi 3. After 1 min acclimation period during which a uniform white screen was presented to establish baseline locomotor activity, fish were exposed to 18 consecutive looming-dot stimuli. Each stimulus consisted of a black circle originating at the centre of the screen and expanding to fill the display over 2.8 s, followed by 1 s presentation at maximum size and 1 s inter-stimulus interval with a white background (4.8 s per stimulus; total exposure time, 86.4 s). Fish were collected 15 min after the end of LD-exposure.

### Whole-body cortisol assay

Whole-body samples were collected and immediately snap-frozen in liquid nitrogen. Samples were stored at -80°C until processing. Samples were homogenised completely and then cortisol levels were measured using a Homogeneous Time-resolved Gluorescence-based competitive immunoassay (HTRF Cortisol Detection Kit, # 62CRTPEG, Revvity, USA) according to the manufacturer’s instructions. Fluorescence signals were measured using a CLARIOstar microplate reader (BMG Labtech, Ortenberg, Germany).

### Sample preparation

All samples were collected before feeding within a 2.5 h morning window (08:30-11:00) to minimise circadian variation. Adult zebrafish from *Tg(oxt:EGFP)^wz01^* and *Tg(star:bPAC-2A-tdTomato)^uex300-/-^ and Tg(star:bPAC-2A-tdTomato)^uex300^ ^+/-^* lines were sampled under basal conditions (pre-LD) or 15 min following looming-dot (LD) exposure (post-LD). Preoptic areas (POA) were dissected using established anatomical landmarks (Supplementary Fig. 1), and tissues were either snap-frozen in liquid nitrogen or fixed in 4% paraformaldehyde (PFA, # P6148, Sigma-Aldrich, St. Louis, MO, USA). Frozen tissues were stored at -80°C until processing, except those designated for snMultiome analyses, which were stored at -140°C until processing. PFA-fixed samples were dehydrated in methanol and stored at -20°C until further use.

### Preparation of snMultiome libraries and sequencing

For snMultiome analysis, four experimental groups were used: control (*Tg(oxt:EGFP)*^wz01^) and bPAC+ fish, each under basal conditions or 15 min following LD exposure. Nuclei were isolated from pooled POA tissue obtained from 12 adult (8-month-old) fish per group using a sucrose-gradient protocol adapted from Ayhan et al.^85^ with minor modifications (Supplementary Note 6). snMultiome libraries were generated according to the manufacturer’s protocol (10x Genomics, CG000338 • Rev F) using the Chromium Next GEM Single Cell Multiome ATAC + Gene Expression Reagent Bundle (#1000285, 10x Genomics, Pleasanton, CA, USA), the Chromium Next GEM Chip J Single Cell Kit (#1000234, 10x Genomics, Pleasanton, CA, USA), and index kits (#1000212: Single Index Kit N Set A, #1000215: Dual Index Kit TT Set A, 10x Genomics, Pleasanton, CA, USA). Briefly, approximately 10,000 nuclei were loaded per group targeting recovery of 5000 nuclei. Isolated nuclei were transposed and partitioned, followed by reverse transcription of mRNA and barcoding nucleotides into nanoliter-scale Gel Beads-in-emulsion. Barcoded nucleotide fragments were purified, amplified and indexed for library construction. Libraries were sequenced on a NovaSeq (Illumina, San Diego, CA, USA) by University of Exeter Sequencing Facility (Supplementary Table 2).

### Single-nucleus multiome sequencing and data preprocessing

#### Preprocessing

Sequencing files were processed with Cell Ranger ARC (v2.0.0, 10x Genomics) using the *Danio rerio* reference genome assembly (danRer11) and Ensembl annotation release 111 (cellranger-arc count), following the manufacturer’s recommendations and a modified script of Chen et al. (2025)^86^. Output RNA count matrices and ATAC fragments were imported into Seurat object using Seurat (v5.3.0)^87^ and Signac (v1.14.0) in R (v4.3.3)^88^.

#### Quality filtering

Low-quality nuclei were removed using the following thresholds: nCount_RNA < 200 or > 25,000; high percent mitochondrial reads (percent.mt) > 2; high nucleosome signal > 2 (mononucleosomal/nucleosome-free reads ratio); and low transcription start site (TSS) enrichment < 2.

#### RNA preprocessing and integration

After QC, RNA counts were normalised with SCTransform^89^ regressing out total counts, mitochondrial gene ratio, and cell-cycle score (CC.Difference). Principal component analysis (RunPCA) was performed for linear dimensional reduction. Sample integration across conditions was performed using Harmony^90^ on the PCA space 2-150. Graph-based clustering (Leiden algorithm) was applied using PCA components 2-150 at a resolution of 3. UMAP visualisations were generated from the integrated embeddings (Supplementary Fig. 3).

#### ATAC preprocessing and integration

For snATAC data, peaks were called per sample with MACS3^91^ via Signac’s CallPeaks() using parameters: -g 1.4e9 -f BEDPE --keep-dup all -B --SPMR --nomodel --extsize 200 --shift -100 -q 0.05 --call-summits. Per-sample peak sets were merged with reduce() to create a union peak set. We removed peaks on nonstandard chromosomes, peaks with length >10,000 or <20 bp, and peaks overlapping the zebrafish blacklist^92^. The union peak set was used to construct a Signac peak assay for each sample. TF-IDF normalisation (RunTFIDF), top feature selection (FindTopFeatures), and linear dimensional reduction (RunSVD) were applied in sequence with default parameters in Signac. Harmony was used to integrate the LSI space (2:150) across samples.

#### Multimodal (RNA + ATAC) analysis and clustering

We built a joint neighbor graph using weighted nearest neighbor (WNN) framework in Seurat to combine RNA (PCA) and ATAC (LSI) modalities. Clustering was performed on harmonised PCA components 1-50 and LSI components 1-50 using the Leiden algorithm at resolution = 2 using RunUMAP() and FindClusters(). UMAPs were computed for visualisation. Peak calling was repeated on aggregated reads for resolved cell types to refine peak sets for cell-type-specific analyses. Cell-type annotation used marker DEGs and literature-supported markers^93^, neuropeptidergic POA subpopulations were assigned based on canonical preoptic neuropeptide-associated gene expression (*oxt, avp, th, th2, sst1.1, galn, npvf, fshb, agrp, pmch, pomc, hcrt, npffl, nmbb, nmba, edn1, edn2, edn3b, calca, prlh2, kiss1, npy, pyya, vip, ccka, penka, penkb, nts, crhb, trh, tshba, tshbb, gnrh3, gnrh2, lhb, cga*). Clusters with <100 cells were excluded from downstream analyses.

#### Peak-to-gene linkage (peak-gene correlations)

Peak-gene links were computed with Signac::LinkPeaks(). Pearson correlations between gene expression and accessibility of peaks within 100 kb of each gene TSS were calculated. Expected correlations were modelled accounting for GC content, accessibility, and peak length to derive Z-scores and empirical p-values. Significant links were filtered with p < 0.05 and Pearson r > 0.05, requiring both the gene and the linked peak to be present in ≥10 nuclei.

#### Gene signature scoring and visualisation

Gene set activity scores were calculated with AUCell algorithm^36^. Three signatures were scored: immediate-early genes (IEG signature; *fosaa, fosab, fosb, fosl2, itm2cb, egr1, egr2a, egr2b, egr3* and *ier2a*), glucocorticoid and mineralocorticoid receptors (GR/MR signature; *nr3c1* and *nr3c2*) and *fkbp5* alone. The scores were visualised on UMAPs and heatmaps (Fig. 2a).

#### Pseudobulk aggregation and normalisation

We generated pseudobulk profiles by summing counts per gene or peak for each cluster or, where applicable, splitting cells into two pseudoreplicates using a custom R function adopted from Pérez-Posada et al., 2025^94^. We also computed a gene x cluster matrix of fraction-expressing cells using a custom R function with the parameter min_counts = 1. To mitigate bias in gene expression normalisation due to large differences in cluster size (cell counts), we applied a cell-weighting scheme: *wij* = 1 − *exp*(−*Cij*) = 1 − *exp*(− *aij*⁄*bij*); for each gene “i” in cluster “j”, where Cij = aij/bij (aij = the number of counts of gene “i” in cluster “j”; bij = the number of counts of gene “i” in the rest of the cells not belonging to cluster “j”). Genes with < 30 total counts or expressed in < 3 cells in a given cluster were excluded. The pseudobulk count matrix was normalised with DESeq2^95^ (DESeqDataSetFromMatrix(design = ∼ condition)) and counts (normalised = TRUE). Normalised counts were multiplied by cell weights to produce a cell-weighted normalised expression matrix for downstream analyses.

#### Co-occurrence and WGCNA analyses

Co-occurrence was computed on the pseudobulk normalised matrix via Pearson correlation with bootstrapping/subsampling using a custom wrapper (treeFromEnsembleClustering()) adopted from previous studies^94, 96^ (parameters: h = c(0.75, 0.9), p = 0.01, n = 10000, bootstrap = FALSE, clustering_algorithm = “hclust”, clustering_method = “ward.D2”, cor_method = “pearson”). WGCNA^40^ was applied separately to each of the four pooled libraries, with the clusters of the library as samples (the counts of all nuclei of a cluster summed; 54 clusters), so the networks have no replicates. Low-count genes were removed, counts were normalised with DESeq2 size factors, and genes with a coefficient of variation of at least 1 were z-scored (Supplementary Note 2, Table SN2-1). Module preservation across conditions (modulePreservation^97^; 200 permutations) and leave-one-cluster-out stability were assessed for the modules underlying AG35.0, AG35.1, AG45 and AG27 (Supplementary Note 2). We selected soft-threshold powers for each condition (cont_preLD:5, cont_postLD: 6, bPAC_preLD: 6, and bPAC_postLD: 9) as it resulted in the highest fit to a scale-free topology model^98^. Adjacency matrices were converted to a topological overlap matrix (TOM), hierarchical clustering was performed (method = “ward.D2”), and dynamic tree cutting (cutreeDynamic) was used with deepSplit = 3, pamRespectsDendro = FALSE, and minClusterSize = 30. Modules were classified as “specific (s)” or “mixed (m)” based on the number of outliers (value > (1.5 × standard deviation) + mean) on the distribution of upper quartiles of expression in cell clusters of the genes in that module. For example, a module was classified as “s” if only one cluster clearly showcased a higher expression of the genes of that module. Module expression profiles were normalised per module and visualised with ComplexHeatmap^99^. Aggregated gene sets (AGs) were generated for each cluster by pooling, from each module assigned to that cluster, up to 50 genes with the highest module membership (signedKME > 0.7).

#### TF expression, motif enrichment, and module graph analysis

Transcription factors (TFs) were annotated using AnnotateFeatures() with following parameters: assays = “RNA”, species = “Danio_rerio”, Ensembl_version=111, db = c(“TF”) and subset from the pseudobulk matrix. TF connectivity to each module membership was calculated by correlating the expression profile of a given TF with each module eigengene. Promoters of genes from each module were tested for motif enrichment using HOMER suite^100^ (findMotifsGenome.pl -p 12 -mis 3 zebrafish -start -2000 -end 1000), using a background drawn from promoters from genes outside the module. Motifs with q < 0.1 were retained and compared to JASPAR 2022 database^101^. We constructed module-wise similarity graphs using the R package igraph^102^ by combining (i) TOM cross-connections, (ii) motif-enrichment profile similarity, and (iii) TF-connectivity similarity; edges retained using graph_from_adjacency_matrix() with parameters: mode =“upper”, weighted = TRUE, diag =FALSE. Community detection used label propagation (cluster_label_prop()) and the list of instances of co-occurring module-module edges as weights for the parameter: weights. Signac 1.14.0 was also used for finding TF binding motifs for top 3 LD responsive cell cluster analysis with JASPAR 2020 database. Co-expression network of aggregated gene set (AG) from WGCNA modules for SST-MR (cluster 45:*sst1.1*+) was constructed and visualised by Cytoscape (v3.10.3)^103^.

#### Gene Ontology (GO) enrichment and DEG/DAR analysis

GO enrichment used topGO^104^(classic Fisher test with elim algorithm) and visualised with ggplot2^105^. Differentially Expressed Genes (DEGs; Supplementary Data 11) were identified for each cluster with DESeq2 (Wald test; glmGamPoi dispersion fit), fitting each comparison (LD versus pre-LD within genotype; genotype within condition) separately on the two groups compared, and were defined as adjusted p < 0.1 (Benjamini-Hochberg) and |log2FC| > log2(1.5). Because pseudobulk profiles were generated from two pseudoreplicates of a single pooled library per condition, adjusted *p* values reflect sampling variation of nuclei and not between-animal variation^106^; the threshold was therefore used to nominate candidates for further testing in independent animals. At adjusted *p* < 0.05, 69% of the DEGs were retained, including the IEG-signature genes and the candidate genes *npffr2a*, *ptp4a2b* and *sat1a.2* in SST-MR (Supplementary Data 21). DE genes used for network inference are described under ANANSE analysis. Differentially accessible regions (DARs) were identified among regions detected in more than 20% of cells per cluster by |log2FC| > 1 of peak counts and p < 0.05 (DESeq2 Wald test on pseudobulk peak counts) and visualised with ggplot2.

Cross-species comparison. 54 zebrafish POA clusters (clusters with fewer than 30 nuclei excluded) were compared with 452 C4-level clusters of the human hypothalamic atlas^63^ (at most 2,000 nuclei per cluster; 156 C3-level clusters were analysed in parallel) using log-normalised RNA expression. Zebrafish genes were mapped to human genes with the ZFIN orthology table^107^. All orthologue pairs were retained and expression values for paralogs mapped to the same human gene were averaged, so that teleost-duplicated genes were not discarded. Genes detected in at least 10 nuclei in both species formed the shared space (11,757 genes). MetaNeighborUS (MetaNeighbor 1.22.0^108^; fast version, symmetric output) was run on the 1,046 genes that were highly variable in both species, and the mean AUROC of each cluster pair is reported. The best match was re-tested using all shared genes, and across ten independent down-samplings to 200 nuclei per cluster. Marker overlap (top 100 markers per cluster) was tested with a one-sided Fisher test and Benjamini-Hochberg correction. For SST-MR, MetaNeighbor was run on curated neuropeptide, receptor and transcription-factor gene sets, compared with random gene sets of equal size, and again after removal of the shared marker genes (Supplementary Data 19).

#### ANANSE analysis and TF network inference

ANalysis Algorithm for Networks Specified by Enhancers (ANANSE) analyses^41^ were run with help of the Anansnake workflow^109^. Pseudobulk profiles for gene expression and peak count matrix were exported using export_CPM_scANANSE() and export_ATAC_scANANSE(). Before running ANANSE, the vertebrate motif database (gimme.vertebrate.v5.0) was adapted for zebrafish using gimme motif2factors command with multi-species orthologous references, generating danRer11.gimme.vertebrate.v5.0.motif2factors.txt with the following parameters: --new-reference danRer11 --ortholog-references GRCh38.p13 GRCm38.p6 GRCg6a ARS-UCD1.2 phaCin_unsw_v4.1 UCB_Xtro_10.0 BraLan2 xenTro9 fr3 oryLat2 oreNil2. ANANSE binding was computed with a Jaccard cutoff of 0.2, using the genome FASTA, cell-type pseudobulk peak tables, and motif lookup. Networks were generated with --full-output, and ANANSE influence was run for contrasts with parameters -n 20 -i 500_000. Differential networks and influence scores were imported into R for downstream graph analysis and visualisation (by using igraph). Downstream DEG sets were compared (e.g., Post-LD vs. Pre-LD or bPAC+ vs. Control). Logistic regression models of network features versus DEG membership were fit using glm(family = binomial(link = “logit”)).

##### Differential expression for network inference

Pseudobulk counts (two pseudoreplicates per cluster, genotype and condition) of TRH-1, AVP-CRH, AVP and SST-MR (clusters 15.1:*trh*+, 35.0:*crhb/avp*+, 35.1:*avp*+ and 45:*sst1.1*+) in the four conditions were analysed jointly with DESeq2 in the seq2science/anansnake workflow (apeglm shrinkage), with LD versus pre-LD contrasts within each genotype and genotype contrasts within each condition. Genes responding to LD (|log2FC| > 1 and adjusted p < 0.1, or nominal p < 0.001 for AVP) were used to nominate candidate regulators and targets for network inference, rather than as a definitive list of DEGs. These genes therefore differ from those reported in Supplementary Data 11, which derive from separate pairwise models. Influential factors had an influence score > 0.8 (the top 20% of the rank-scaled scores of each network) and |log2FC| > 1; bPAC+-primary factors had an influence score below 0.5 in control animals. The counts at each step are reported in Supplementary Note 4.

##### Quantification of the TF-target response

DE genes after LD (see ANANSE analysis) annotated as TFs in the ANANSE motif database were counted as DE TFs, and DE genes predicted to be targets (interaction score > 0.8) of at least one TF as DE targets. The TF-target network was treated as a directed bipartite graph (regulators in one node set and DE targets in the other as in Fig. 4g–i; a DE TF that is also a target appears in both sets, and chains of regulation through intermediate TFs are not modelled); for each cluster and genotype, we counted nodes and edges and calculated TF out-degree, target in-degree (paired Wilcoxon and Mann-Whitney tests) and bipartite density. Regulatory convergence on the IEG targets was measured as their in-degree, expressed as the fraction of the TFs of the matrix with an edge (interaction score > 0.8), and checked against the weighted binding of the same edges (Supplementary Note 2). To separate size from connectivity, bPAC+ DE targets were sub-sampled to the number of control targets (5,000 draws). Genotype-specific DE sets were compared with an exact binomial test, and robustness was assessed at stricter thresholds (Supplementary Note 2). Each network derives from one pooled pseudobulk run, so the reported counts carry no measure of variability across animals.

### CUT&RUN of the mesopreoptic area

#### Nuclei extraction

The mesopreoptic area (mPO) was micro-dissected under a microscope on the basis of the *oxt*:EGFP signal from 13-month-old female bPAC- and bPAC+ fish, before (pre-LD) and after (post-LD) LD exposure. Tissue from 15 animals was pooled per sample for nuclei extraction. Tissue was incubated in 100 µL CUTANA Nuclei Extraction Buffer (NEB; 21-1026, EpiCypher) for 5 min on ice, triturated 10 times through a 300 µm glass pipette and then ground 20 times with a plastic pestle. The pestle was rinsed with a further 100 µL NEB, which was added to the sample tube and incubated for 5 min on ice. The suspension was filtered through a MACS SmartStrainer (30 µm; 130-098-458, Miltenyi Biotec) and centrifuged at 500 × g for 5 min at 4 °C. The pellet was resuspended in 100 µL wash buffer and centrifuged at 500 × g for 10 min at 4 °C, and the nuclei were resuspended in 105 µL wash buffer.

#### CUT&RUN

CUT&RUN was performed with the CUTANA ChIC/CUT&RUN Kit (14-1048, 24 reactions; EpiCypher) following the manufacturer’s manual (version 6) and as described^110^, using an estimated 14,600-23,100 nuclei per reaction (ultra-low-input conditions). Histone modifications were targeted with an Acetyl-Histone H3 (Lys27) (D5E4) rabbit monoclonal antibody (H3K27ac; 8173T, Cell Signaling Technology) and a Mono-Methyl-Histone H3 (Lys4) (D1A9) rabbit monoclonal antibody (H3K4me1; 5326T, Cell Signaling Technology). The H3K27me3 antibody (positive control) and the rabbit IgG antibody (negative control) of the kit were used as controls. SNAP-CUTANA K-MetStat Panel spike-in nucleosomes were added to the control reactions and E. coli spike-in DNA to all reactions. For each of the four conditions (bPAC- and bPAC+, pre-LD and post-LD), six reactions were performed: H3K4me1 and H3K27ac in two biological replicates each, plus single H3K27me3 and one IgG reaction, for which the nuclei of replicates 1 and 2 were combined. This gave 24 reactions in total.

#### Library preparation and sequencing

Sequencing libraries were prepared from the CUT&RUN DNA using the NEBNext Ultra II DNA Library Prep Kit for Illumina (E7645, New England Biolabs) and sequenced on an Illumina NovaSeq X (1.5B) platform as 150 bp paired-end reads. Both steps were performed by the University of Exeter Sequencing Facility.

#### Data analysis

Paired-end reads of the two flow cells were combined per reaction and aligned to the GRCz11 (danRer11) genome with Bowtie2^111^ (--local --very-sensitive-local --no-mixed --no-discordant -I 10 -X 700), following published CUT&RUN guidelines^112^. Alignments with MAPQ < 10 were removed with SAMtools^113^, alignments in blacklisted regions (danRer10 blacklist of the Yue laboratory^92^, lifted over to danRer11) with BEDTools^114^ and duplicates with Picard (Broad Institute). E. coli spike-in reads were used for quality control only and not for normalisation, because equal nuclei input across reactions could not be guaranteed. Peaks were called for each reaction with MACS3^91^ (-f BAMPE --keep-dup all), using the IgG reaction of the same group as control: narrow peaks at q < 0.01 for H3K4me1 and H3K27ac and broad peaks (--broad-cutoff 0.1) for H3K27me3.

#### Differential peaks

Peaks detected in both replicates of a group were merged across the four groups into a single reference set per mark, yielding 129,669 H3K4me1 and 83,082 H3K27ac peaks for testing. Fragments per peak were counted with deepTools multiBamSummary^115^ (--extendReads), and peaks with fewer than 10 fragments in total were excluded. The resulting counts were analysed with DESeq2^95^ (design ∼ group, median-of-ratios size factors with the poscounts estimator, Wald test), testing for genotype effects within each condition, condition effects within each genotype, and the genotype x LD interaction. Peaks with adjusted p < 0.05 and |log2FC| ≥ 1 were considered differential. Spike-in-derived size factors apply a single global shift per group that cannot be separated from differences in nuclei input, and IgG-subtraction yields additional calls at low-count peaks. Both alternatives are reported for reference only (Supplementary Data 15). Coverage tracks were computed with deepTools bamCoverage in 20 bp bins, scaled by the DESeq2 size factors and averaged per group with bigwigAverage. Genotype differences before and after LD were compared by the Spearman correlation of log2FC.

#### Integration with the snMultiome data

Cluster-accessible regions were the snATAC-seq peaks of SST-MR, AVP and AVP-CRH (Signac^116^) with fragments in at least 5% of the nuclei of the cluster and a pseudobulk CPM of at least 1. CUT&RUN peaks overlapping these regions by at least 1 bp were assigned to the corresponding cluster, and H3K4me1 peaks with no overlapping H3K27ac peak were designated H3K4me1-only. The overlap of differential and non-differential peaks with cluster-accessible regions was first compared with Fisher’s exact test. Because peak width, signal (DESeq2 baseMean) and H3K27ac co-occupancy differed between the groups, the comparison was repeated as a Mantel-Haenszel odds ratio stratified by deciles of width and signal, and by H3K27ac co-occupancy. The direction of differential peaks was compared with the bPAC+/bPAC- log2 ratio of pseudobulk accessibility of the same cluster (binomial test of sign agreement). Loci where IgG or H3K27me3 also differed between genotypes (at least 2-fold, same direction) were flagged as genomic rather than histone-mark differences. Peaks were linked to a gene when they overlapped its gene body ± 20 kb. Differential peaks were also intersected (≥ 1 bp) with the 166,357 accessible regions used for ANANSE binding. For each network (four clusters, two genotypes, pre- and post-LD), the predicted binding probability of its 10 highest-ranked TFs at the overlapping region was read from the ANANSE output (pre-LD peaks with pre-LD networks, post-LD peaks with post-LD networks), and a TF-target link was assigned when the probability was ≥ 0.5 and a target of that TF lay within 100 kb of the peak.

#### Tests of the ANANSE gene sets

For each cluster, we selected 10 TFs with the highest influence score in the LD comparison of each genotype^41^. These TFs, their targets, and the subset of targets that were acute stress-responsive DEGs were each partitioned into bPAC+-specific, shared and control-specific sets. Acute stress-induced DEGs were separately partitioned into those induced only in bPAC+ fish and those induced in both genotypes. log2FC values were corrected for peak strength by subtracting the median log2FC of cluster-accessible peaks in the same baseMean bin (50 quantiles), and the score of a gene was the mean corrected log2FC of its linked cluster-accessible peaks. The median score of each set was compared with 2,000 random gene sets matched for the number of peaks per gene (two-sided; Benjamini-Hochberg adjustment). Genes differentially expressed between genotypes after LD (snMultiome pseudobulk, adjusted p < 0.1; Supplementary Data 11) were scored by the mean log2FC of all linked peaks and ranked against random genes with a similar number of peaks (one-sided, in the direction of the expression change; Bonferroni correction for genes x marks). Known motifs were tested with HOMER^100^ (-size given; q ≤ 0.05) in two sets of comparisons. First, cluster-assigned differential peaks (sets of at least 10 peaks) were tested against all tested peaks of the same mark within the accessible regions of the same cluster. Second, all peaks higher or lower in bPAC+ fish, before or after LD, were pooled per mark and across marks, and assessed against all tested peaks.

### RNA preparation and real-time qPCR

Adult brains were dissected in ice-cold PBS and then snap-frozen in liquid nitrogen. Samples were kept at -80°C until further processing. Samples were homogenised for one minute in Trizol^®^ Reagent (#15596026, Invitrogen, CA, USA) using a pestle. Total RNAs were extracted according to the manufacturer’s instructions and kept at -80°C until further use. cDNA was synthesised using a High-Capacity RNA-to-cDNA™ Kit (#4388950, Applied Biosystems, Waltham, MA, USA) following the manufacturer’s protocol. Quantitative real-time PCR (qPCR) was performed using PowerUp™ SYBR™ Green Master Mix (#a25742, Applied Biosystems, Waltham, MA, USA) and gene-specific primers (DNA oligos were synthesised by IDT, Coralville, IA, USA). Primer sequences are provided in Supplementary Table 7.

#### In situ HCR in whole-mount adult zebrafish brains

Spatial transcript visualisation in whole-mount adult zebrafish brains was performed using a modified TRISCO protocol^117^ (Supplementary Note 7). Fixed and dehydrated brains were delipidated in 100% dichloromethane (DCM; #270997, Sigma-Aldrich, St. Louis, MO, USA) overnight, washed twice in 100% methanol, bleached in 5% hydrogen peroxide in methanol overnight at 4°C, and washed again in methanol. Samples were either processed immediately or stored at -20°C until further use. For probe hybridisation, polyvinyl sulfonic acid (PVSA; 0.15 mg/mL) was included in all buffers except amplification buffer. Samples were equilibrated in pre-warmed 50% formamide wash buffer, then incubated overnight at 37°C in 50% formamide hybridisation buffer with gentle rotation. DNA probes (synthesised by IDT, Coralville, IA, USA) were applied at a final concentration of 4 pmol/mL per probe (per two brains) in 50% hybridisation buffer and incubated for 48 h at 37°C, followed by four 15-minute washes in pre-warmed 50% formamide wash buffer and two brief washes in 5× SSCT at room temperature. For in situ HCR, samples were incubated overnight in amplification buffer at 4°C. HCR hairpins h1 and h2 (60 pmol/mL each, HCR™ Amplifier, Molecular instruments, Los Angeles, CA, USA) were snap-cooled separately and added to amplification buffer at a final concentration of 36 pmol/mL. After replacing pre-amplification buffer with the hairpin solution, samples were incubated for 2 days at 4°C. Post-amplification washes included three 1-h washes in 5× SSCT at room temperature and sequential washes in 500 mM Tris-HCl (pH 7.0), including an overnight wash at 4°C. For tissue clearing, samples were dehydrated in 100% methanol (two 1-h washes at room temperature, then overnight at 4°C), rinsed in 66% DCM/33% methanol, incubated twice for 10 min in 100% DCM, and transferred to dibenzyl ether (DBE, #108014, Sigma-Aldrich, St. Louis, MO, USA) for ≥2 h, with optional buffer replacement to improve optical clarity prior to imaging.

### Imaging and analysis

Confocal stacks through the adult preoptic area were recorded using a Zeiss LSM 880 with Airyscan FAST with PApo 10×/0.45 -dry or 25×/0.8 -oil objective in Airyscan mode. Z-stacks were analysed using ImageJ (FIJI, 1.53c)^118^. Corrected Total Cell Fluorescence (CTCF) was calculated as integrated density -(Area of cells × Mean fluorescence of background reading).

### Novel tank test

Adult female zebrafish (6-8 months old) were transferred to a behavioural testing room 24 h before experimentation and housed in groups of 10 in a 3 L tank. All experiments were conducted between 09:00 and 14:00, and fish were not fed in the morning of the testing. Behavioural assays were performed in a transparent acrylic cuboidal tank (13.5 × 6 × 9 cm; L × W × H) filled with 500 mL of system water. Illumination was maintained at 700 lux at the water surface throughout testing.

Individual fish was introduced to the novel tank and allowed to acclimatise for 15 min before recording. Behaviour was then recorded at 30 fps using a Basler ace camera (acA1300-60gm) fitted with an infrared lens. Each trial consisted of three consecutive epochs: (i) a 5-min baseline period preceding looming-dot (LD) stimulation, (ii) a 2-min LD exposure period, and (iii) a 5-min post-LD recovery period. Videos were analysed using EthoVision XT 13 (Noldus Information Technology). Per-frame X-Y coordinates were extracted and processed using a custom Python script to quantify behavioural parameters, including vertical position (mean distance from the tank bottom) and mean swimming speed^21^. Distances from the bottom were expressed on a common scale (cm, for a 500 mL tank; Supplementary Note 5).

### Chemical administration

For endocrine stimulations, animals were subjected to waterborne immersion in 500 mL of system water. Separate experimental groups were treated with either 200 ng/mL hydrocortisone (#H0888, Sigma-Aldrich, St. Louis, MO, USA) for 10 min or corticotropin-releasing factor (CRF; #C3042, Sigma-Aldrich, St. Louis, MO, USA; molecular weight 4,758 Da) at 0.5 mg in 500 mL (1 μg/mL, about 210 nM) for 20 min. Pharmacological manipulation of candidate signalling pathways was performed by immersion. Individual fish were exposed to one of the following compounds, each dissolved in 100 μl of DMSO (#D8418, Sigma-Aldrich, St. Louis, MO, USA) and added to 500 mL of system water (final DMSO concentration 0.02%, v/v, in all groups including the vehicle); the concentrations are final concentrations in the 500 mL bath: 58.9 μM Ginkgolide B (#T2751, TargetMol, Boston, MA, USA), as an antagonist of Spermidine/Spermine N1-acetyltransferase 1 (SAT1)^119^; 60 nM RF-9 (#4061350, Bachem AG, Bubendorf, Switzerland), as an antagonist of neuropeptide FF receptors (NPFFRs)^49^, or 6.25 μM AC-263093 (#T83651, TargetMol, Boston, MA, USA), as a selective agonist of NPFFR2^51^; 13.95 μM Salirasib (#T6163, TargetMol, Boston, MA, USA) as a Ras inhibitor^55^ that is also reported to inhibit PRL (PTP4A) phosphatases^56^. Fish were transferred to the arena 1 h before LD, left for 40 min and then immersed in the drug-containing system water for 20 min; in the experiments presented in Fig. 1b and 1c, fish were left in the arena for 2 to 5 min before LD. Immediately following pharmacological or mock treatment, animals were subjected to the acute looming-dot stress paradigm.

### Hydrocortisone response test

Hydrocortisone response assays were performed using adult female zebrafish (8 months). To minimise handling-induced alterations in endogenous cortisol level, groups of five fish were transferred to a small behavioural arena (16.9-18.7 cm × 8.7 cm × 10 cm) containing 500 mL of system water 1 h before the hydrocortisone treatment to acclamatise. Video was acquired at 30 frames per second using a Galaxy S23 FE smartphone camera (Samsung). Behaviour was recorded for 5 min before hydrocortisone exposure and for 10 min from the onset of exposure, which itself lasted 10 min. Of these recording, the 2 min immediately before exposure and the first 5 min after its onset were analysed. Freezing time in Fig. 5g was measured in the final minute of that window (4-5 min after onset); this window was chosen in advance to limit the contribution of irregular, non-specific responses to the addition of hydrocortisone.

### F0 CRISPR/Cas9 knockout (crispants)

F0 crispants were generated following Kroll et al.^120^. For each of *npffr2a*, *ptp4a2b* and *sat1a.2*, three crRNAs were selected from the predesigned Alt-R CRISPR-Cas9 crRNAs (Integrated DNA Technologies, IDT; Supplementary Table 8, positions in the danRer11 assembly). Each crRNA was annealed with tracrRNA and complexed with Alt-R S.p. Cas9 Nuclease V3, glycerol-free (#10007807, IDT) to form a ribonucleoprotein (RNP) complex, and the three RNPs of a gene were pooled in equal amounts (Cas9 and RNP concentrations, injected volume and stage of the injection as in Kroll et al.^120^). The pools were injected into embryos from the same cross of *Tg(star:bPAC-2A-tdTomato)^uex300^* and *Tg(oxt:EGFP)^wz01^*, the control line of the snMultiome experiments, which gave bPAC+ (*Tg(star:bPAC-2A-tdTomato)^uex300+/-^*) and bPAC- (*Tg(star:bPAC-2A-tdTomato)^uex300^*^−/*-*^) siblings. Mock-injected embryos of both genotypes were injected with Cas9 protein and tracrRNA without crRNAs. At approximately 4 months of age, whole-body cortisol was measured 15 min after LD as described for the other experiments. Genomic DNA was isolated from eye tissue by phenol-chloroform extraction (UltraPure Phenol:Chloroform:Isoamyl Alcohol, 25:24:1, v/v; #11518756, Invitrogen) and genotyped by high-resolution melting (HRM) analysis. The regions around the target sites were amplified with the primers in Supplementary Table 9 (three amplicons for *npffr2a* and two each for *ptp4a2b* and *sat1a.2*, the same for both genotypes), with PowerUp SYBR Green Master Mix (#A25742, Applied Biosystems), and edited fish were identified by a difference in the melting curve from that of uninjected reference samples (bPAC+ fish for the bPAC+ group, *Tg(oxt:EGFP)^wz01^* fish of the same clutch for the bPAC- group) using the HRM genotyping programme of the Eco 48 Real-Time PCR System (PCRmax, Stone, Staffordshire, UK). Fish were selected at random and genotyped, and only fish identified as edited were used as knock-out animals for the cortisol measurement; for *sat1a.2* in bPAC+ fish, only 19 females survived and all of them were genotyped. Editing efficiency, the percentage of genotyped fish identified as edited, was 50% for *npffr2a* (22 fish), 59.1% for *ptp4a2b* (22 fish) and 52.6% for *sat1a.2* (19 fish) in bPAC+ fish and 95.5% for *npffr2a* (22 fish), 92.3% for *ptp4a2b* (13 fish) and 90.5% for *sat1a.2* (21 fish) in bPAC- fish (Supplementary Table 4). All fish identified as edited were included in the cortisol analysis.

### Statistics

Statistical analyses were performed using R (v4.3.3) and GraphPad Prism 10.6.1. Experiments with more than one factor were analysed as factorial designs matching their structure, reporting all main effects and interactions. Cortisol in Fig. 5c was analysed as a complete three-factor design (genotype, acute stress and treatment fully crossed; n = 10 per group, N = 160; two batches crossed with all factors) by three-way ANOVA with Type III sums of squares on square-root values (scale chosen by Box-Cox maximum likelihood), confirmed by a Gamma generalised linear model, a permutation test and an aligned rank transform. Each compound was compared with vehicle within each genotype x stress stratum by Dunnett tests. F0 crispants cortisol (Fig. 5b) was analysed as a 2 x 4 design (genotype and gene disruption) by two-way ANOVA with Type III sums of squares on square-root values, followed by Tukey-Kramer tests of the eight groups (Supplementary Note 1.11). Relative expression obtained by qPCR (Supplementary Fig. 16) was analysed per gene by two-way ANOVA (dGC-OE history x LD) on log2 values with Tukey-Kramer tests (Supplementary Note 1.6). Two-group comparisons used unpaired t tests or Mann-Whitney tests, and Welch, permutation rank-sum, Kruskal-Wallis or equivalence tests were used where the design or the distribution required them. For HCR and imaging data, the animal was the unit of replication, with region treated as a repeated measure (Greenhouse-Geisser correction). Behavioural measures were compared by rank-sum permutation tests with Holm adjustment. F statistics, degrees of freedom, exact p values, effect sizes and 95% confidence intervals for every panel are given in Supplementary Notes 1 and 5; non-significant comparisons are reported with effect sizes rather than as absence of effect. Multiple testing in genomic analyses was controlled by the false discovery rate.

## Data Availability

The single-nucleus Multiome and CUT&RUN sequencing data sets generated in this study can be accessed at Gene Expression Omnibus (GEO, whole project: GSE320318, snRNA-seq reads, snATAC-seq, CUT&RUN-seq reads and processed files such as .RDS Seurat objects, bigWig files; https://www.ncbi.nlm.nih.gov/geo/query/acc.cgi?acc=GSE320318). Source data for the graphs of Figs. 1b, 1c, 2h, 2j, 3g, 5b, 5c, 5d–f, 5g and 5i and Supplementary Figs. 1b, 16 and 17 are provided with this paper. They have been deposited in figshare together with the original confocal microscopy image files (10.6084/m9.figshare.32719890).

## Code Availability

Code that was used to perform data pre-processing, clustering, differential gene expression analysis and the CUT&RUN analysis is available at GitHub repository (https://github.com/minkechoi/Zebrafish_brain_POA_snMultiome).

## Acknowledgements

This work was supported by the UK Research and Innovation (UKRI) Medical Research Council (MRC) grant MR/W028972/1 (SR), Mireille Gillings Professorial Fellowship (SR), Basic Science Research Program of National Research Foundation (NRF) of Korea (2020R1A6A3A03037828) (MC), MRC grant (MR/W017539/1) (JS) and a BBSRC Grant (BB/V014447/1) (JS).

The authors would like to acknowledge the use of the University of Exeter High-Performance Computing (HPC) facility, Bioimaging Centre, Exeter Sequencing Facility, and Aquatic Resources Centre (ARC) in support of this work. Sequencing was performed using equipment (Illumina NovaSeq 6000 and Chromium 10X) funded through a Wellcome Trust Multi-User Equipment Grant (218247/Z/19/Z) awarded to University of Exeter Sequencing Facility. This project utilised equipment (Novaseq X) funded by the BBSRC ALERT mid-range equipment 2024 award (BB/Z515942/1).

The authors thank Dr. Chintan Trivedi for sharing protocols for HCR and Python script for HCR probe designer and Prof Marianne Mueller, Dr Clémence Bernard, Dr Nikolas Nikolao, and Dr Yu Hsuan Carol Yang for critical reading of the manuscript.

## Author Contributions

Conceptualization and study design: M.C. and S.R.; investigation: M.C. and A.T.; formal analysis: M.C.; study supervision: S.R., M.C., A.P. and J.S.; writing-original draft: M.C. in close interaction with S.R.; writing-editing and review: all authors.

