## Supplementary material for "Developmental glucocorticoid excess latently sensitises preoptic neuroendocrine subpopulations to acute stress in adulthood": Supplementary_Data_1_feature_plots_marker_genes.pdf

Feature plots of marker-gene expression

Choi et al. Developmental glucocorticoid excess latently sensitises preoptic neuroendocrine

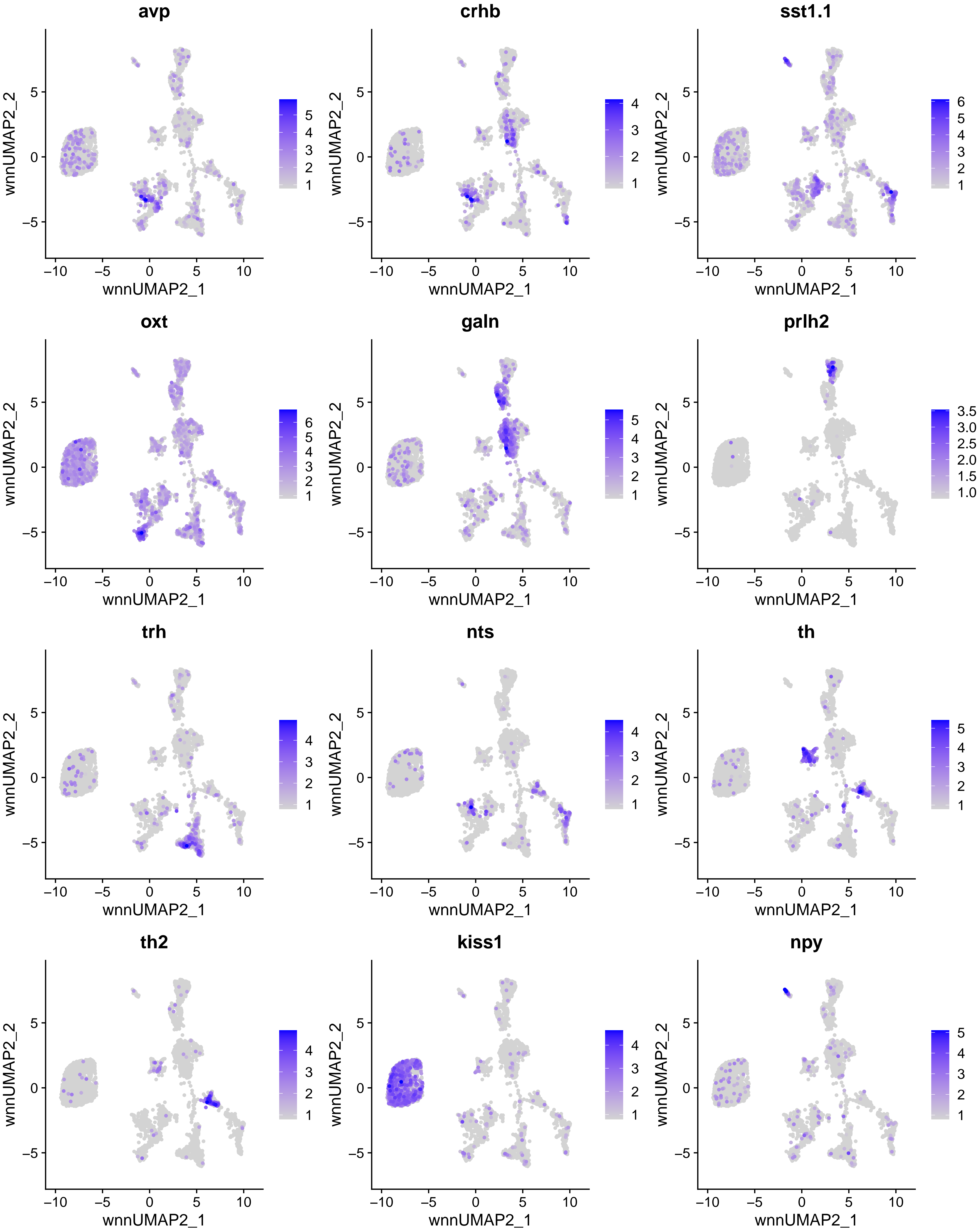

avp
wnnUMAP2_2
5
0
−5
−10 −5 0 5 10
wnnUMAP2_1
5 4 3 2 1
crhb
wnnUMAP2_2
5
0
−5
−10 −5 0 5 10
wnnUMAP2_1
4 3 2 1
sst1.1
wnnUMAP2_2
5
0
−5
−10 −5 0 5 10
wnnUMAP2_1
6 5 4 3 2 1
oxt
wnnUMAP2_2
5
0
−5
−10 −5 0 5 10
wnnUMAP2_1
6 5 4 3 2 1
galn
wnnUMAP2_2
5
0
−5
−10 −5 0 5 10
wnnUMAP2_1
5 4 3 2 1
prlh2
wnnUMAP2_2
5
0
−5
−10 −5 0 5 10
wnnUMAP2_1
3.5 3.0 2.5 2.0 1.5 1.0
trh
wnnUMAP2_2
5
0
−5
−10 −5 0 5 10
wnnUMAP2_1
4 3 2 1
nts
wnnUMAP2_2
5
0
−5
−10 −5 0 5 10
wnnUMAP2_1
4 3 2 1
th
wnnUMAP2_2
5
0
−5
−10 −5 0 5 10
wnnUMAP2_1
5 4 3 2 1
th2
wnnUMAP2_2
5
0
−5
−10 −5 0 5 10
wnnUMAP2_1
4 3 2 1
kiss1
wnnUMAP2_2
5
0
−5
−10 −5 0 5 10
wnnUMAP2_1
4 3 2 1
npy
wnnUMAP2_2
5
0
−5
−10 −5 0 5 10
wnnUMAP2_1
5 4 3 2 1

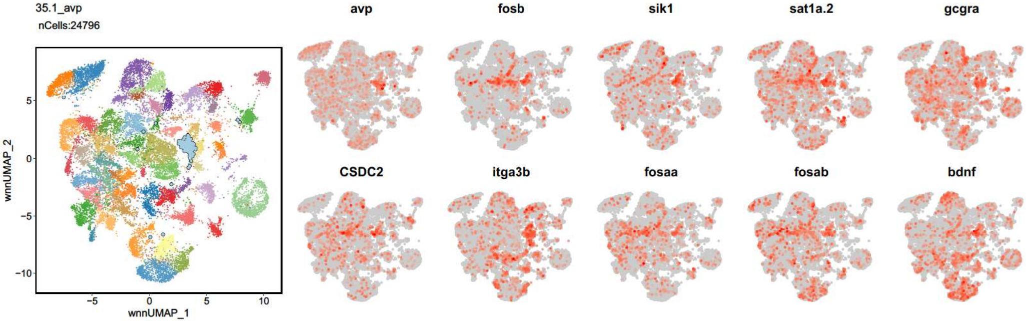

35.1_avp
nCells:24796
wnnUMAP_2
5
0
−5
−10
−5
0
5
10
wnnUMAP_1
avp
fosb
sik1
sat1a.2
gcgra
CSDC2
itga3b
fosaa
fosab
bdnf


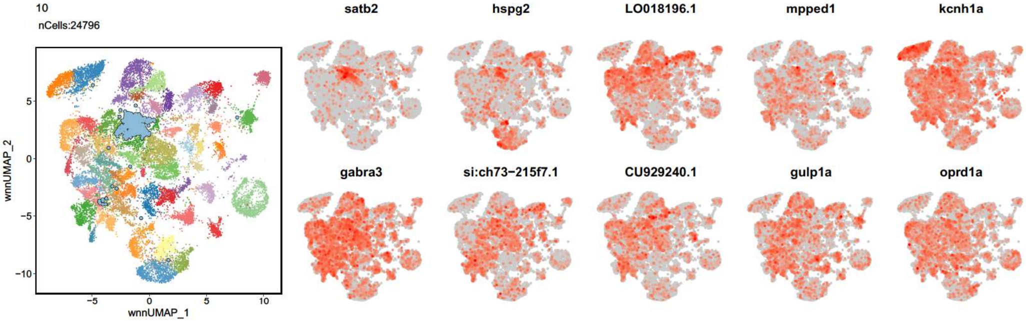

10
nCells:24796
wnnUMAP_2
5
0
−5
−10
−5
0
5
10
wnnUMAP_1
satb2
hspg2
LO018196.1
mpped1
kcnh1a
gabra3
si:ch73−215f7.1
CU929240.1
gulp1a
oprd1a


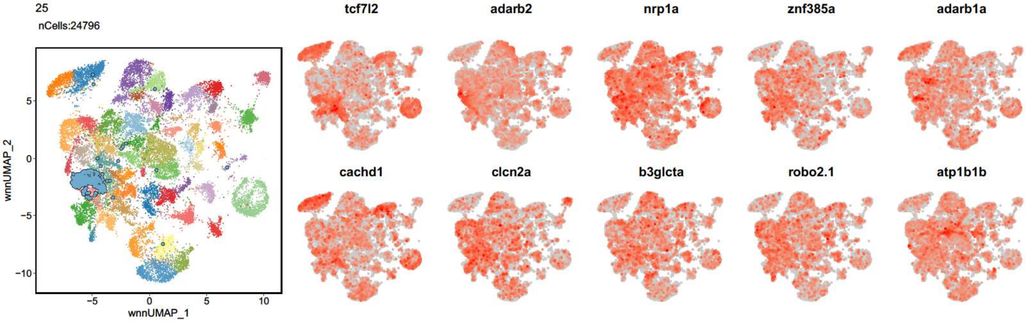

25
nCells:24796
wnnUMAP_2
5
0
−5
−10
−5
0
5
10
wnnUMAP_1
tcf7l2
adarb2
nrp1a
znf385a
adarb1a
cachd1
clcn2a
b3glcta
robo2.1
atp1b1b

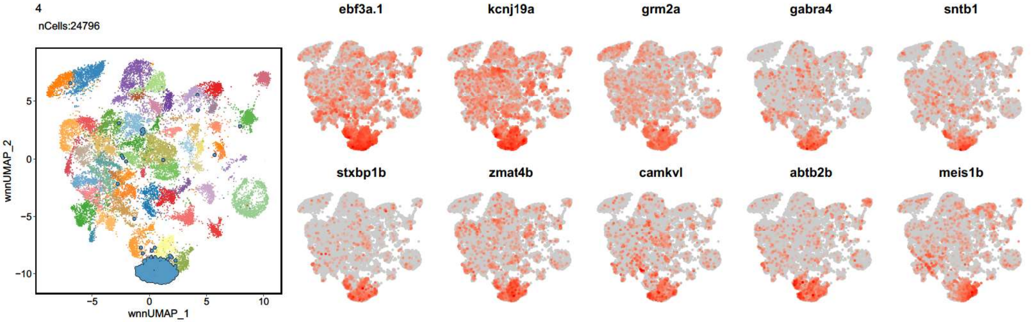

4
nCells:24796
wnnUMAP_2
5
0
−5
−10
−5
0
5
10
wnnUMAP_1
ebf3a.1
kcnj19a
grm2a
gabra4
sntb1
stxbp1b
zmat4b
camkvl
abtb2b
meis1b


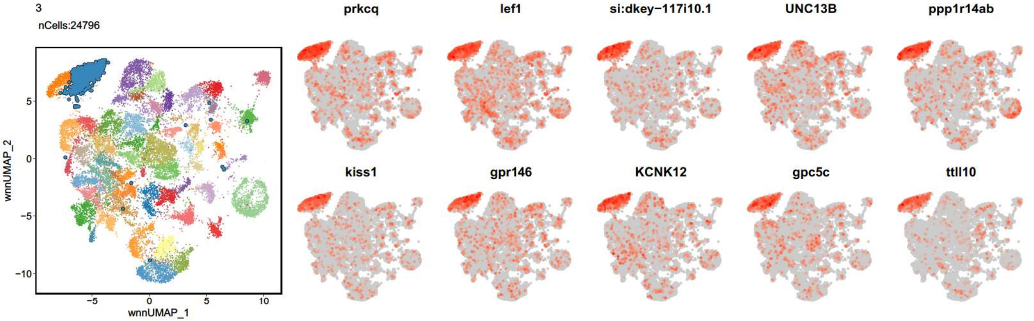

3
nCells:24796
wnnUMAP_2
5
0
−5
−10
−5
0
5
10
wnnUMAP_1
prkcq
lef1
si:dkey−117i10.1
UNC13B
ppp1r14ab
kiss1
gpr146
KCNK12
gpc5c
ttll10


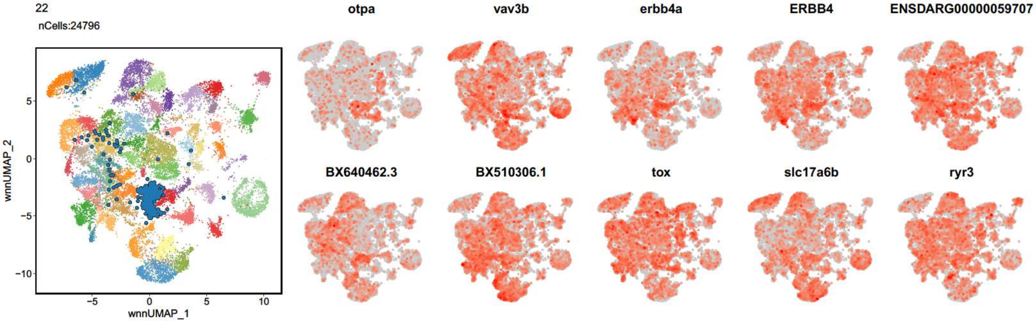

22
nCells:24796
wnnUMAP_2
5
0
−5
−10
−5
0
5
10
wnnUMAP_1
otpa
vav3b
erbb4a
ERBB4
ENSDARG00000059707
BX640462.3
BX510306.1
tox
slc17a6b
ryr3

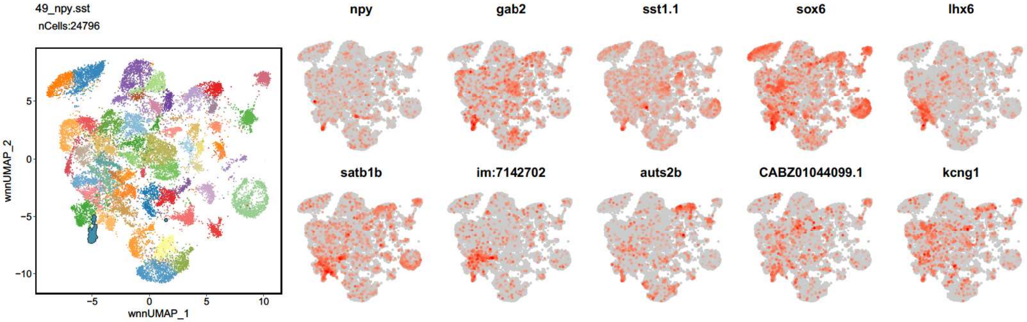

49_npy.sst
nCells:24796
wnnUMAP_2
5
0
−5
−10
−5
0
5
10
wnnUMAP_1
npy
gab2
sst1.1
sox6
lhx6
satb1b
im:7142702
auts2b
CABZ01044099.1
kcng1


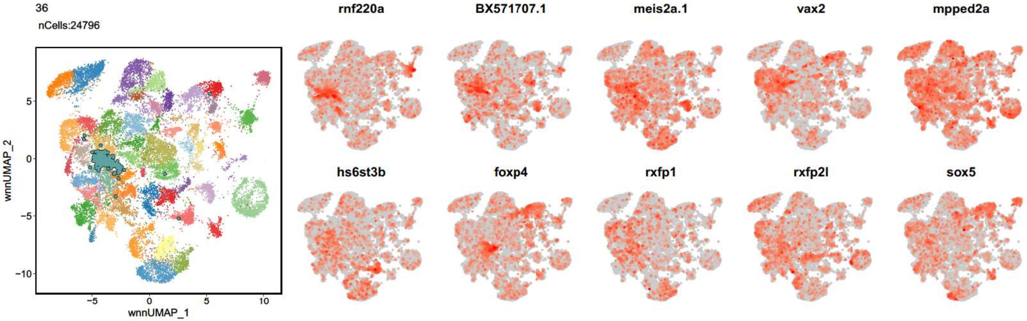

36
nCells:24796
wnnUMAP_2
5
0
−5
−10
−5
0
5
10
wnnUMAP_1
rnf220a
BX571707.1
meis2a.1
vax2
mpped2a
hs6st3b
foxp4
rxfp1
rxfp2l
sox5


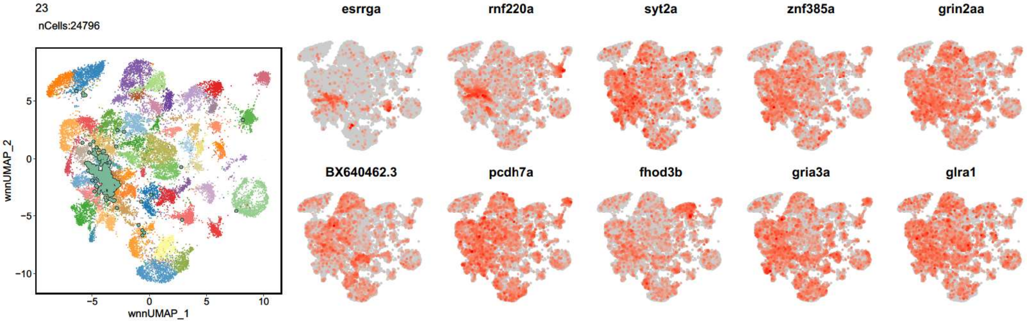

23
nCells:24796
wnnUMAP_2
5
0
−5
−10
−5
0
5
10
wnnUMAP_1
esrrga
rnf220a
syt2a
znf385a
grin2aa
BX640462.3
pcdh7a
fhod3b
gria3a
glra1

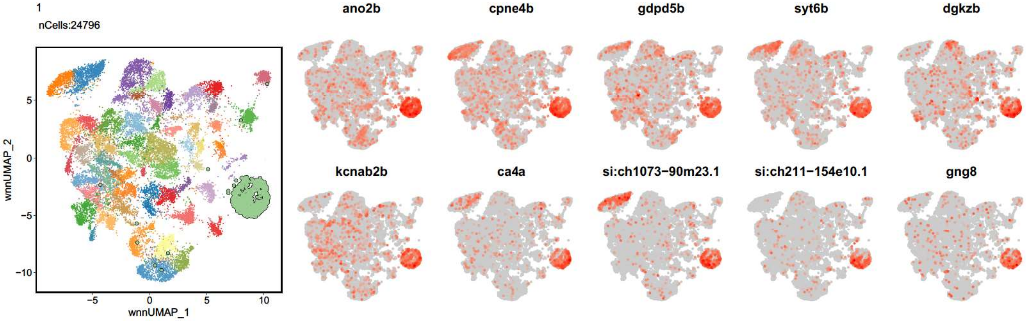

1
nCells:24796
wnnUMAP_2
5
0
−5
−10
−5
0
5
10
wnnUMAP_1
ano2b
cpne4b
gdpd5b
syt6b
dgkzb
kcnab2b
ca4a
si:ch1073−90m23.1
si:ch211−154e10.1
gng8


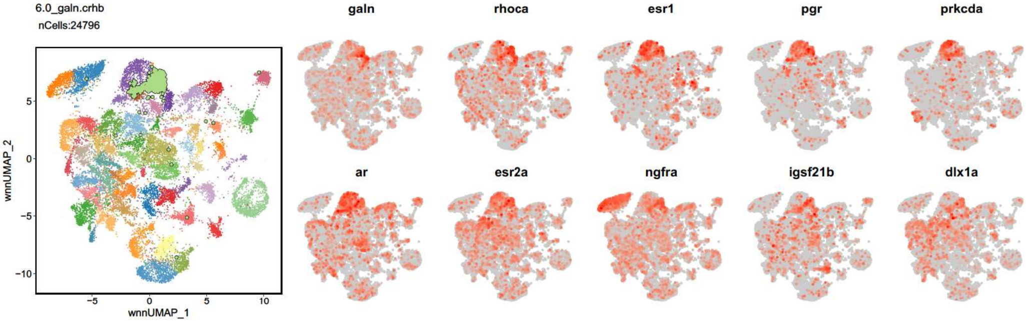

6.0_galn.crhb
nCells:24796
wnnUMAP_2
5
0
−5
−10
−5
0
5
10
wnnUMAP_1
galn
rhoca
esr1
pgr
prkcda
ar
esr2a
ngfra
igsf21b
dlx1a


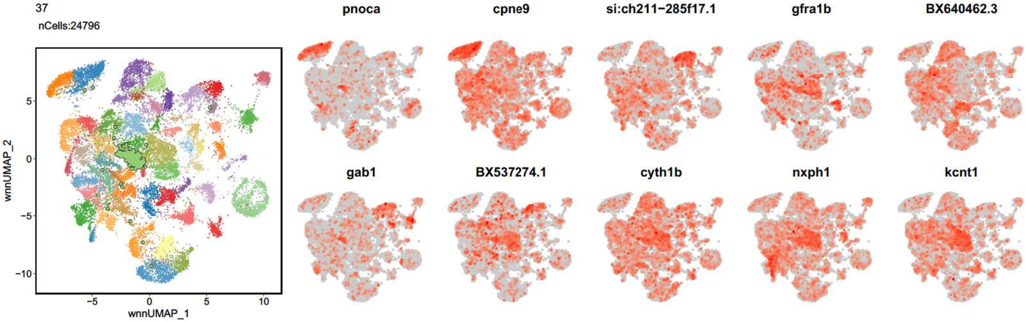

37
nCells:24796
wnnUMAP_2
5
0
−5
−10
−5
0
5
10
wnnUMAP_1
pnoca
cpne9
si:ch211−285f17.1
gfra1b
BX640462.3
gab1
BX537274.1
cyth1b
nxph1
kcnt1

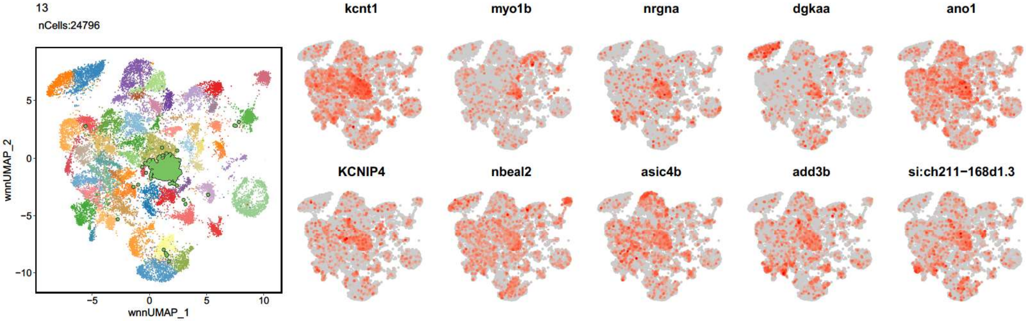

13
nCells:24796
wnnUMAP_2
5
0
−5
−10
−5
0
5
10
wnnUMAP_1
kcnt1
myo1b
nrgna
dgkaa
ano1
KCNIP4
nbeal2
asic4b
add3b
si:ch211−168d1.3


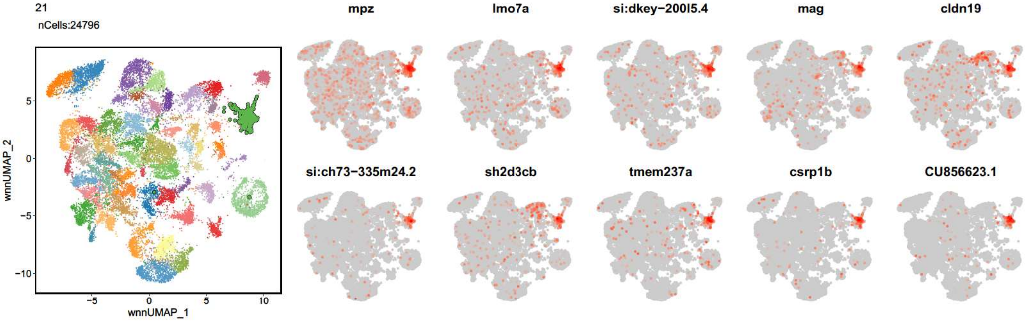

21
nCells:24796
wnnUMAP_2
5
0
−5
−10
−5
0
5
10
wnnUMAP_1
mpz
lmo7a
si:dkey−200l5.4
mag
cldn19
si:ch73−335m24.2
sh2d3cb
tmem237a
csrp1b
CU856623.1


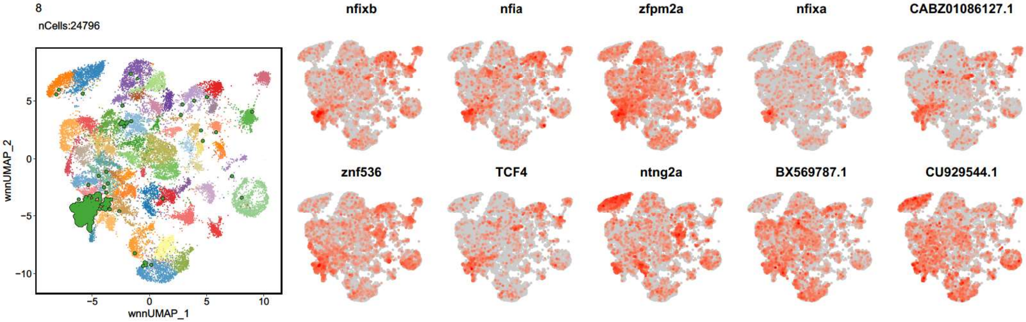

8
nCells:24796
wnnUMAP_2
5
0
−5
−10
−5
0
5
10
wnnUMAP_1
nfixb
nfia
zfpm2a
nfixa
CABZ01086127.1
znf536
TCF4
ntng2a
BX569787.1
CU929544.1

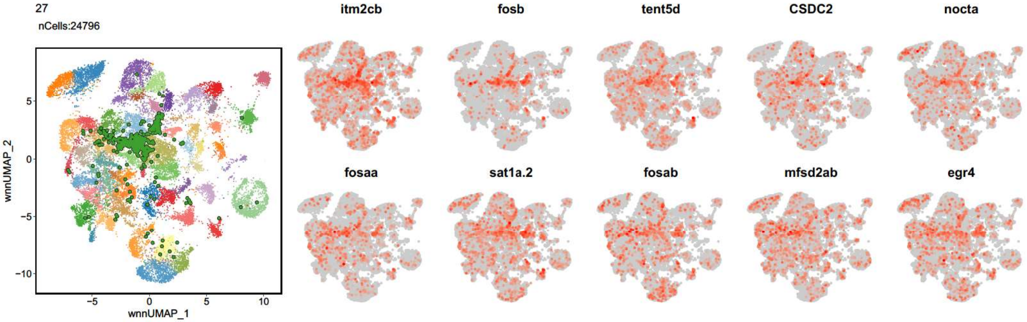

27
nCells:24796
wnnUMAP_2
5
0
−5
−10
−5
0
5
10
wnnUMAP_1
itm2cb
fosb
tent5d
CSDC2
nocta
fosaa
sat1a.2
fosab
mfsd2ab
egr4


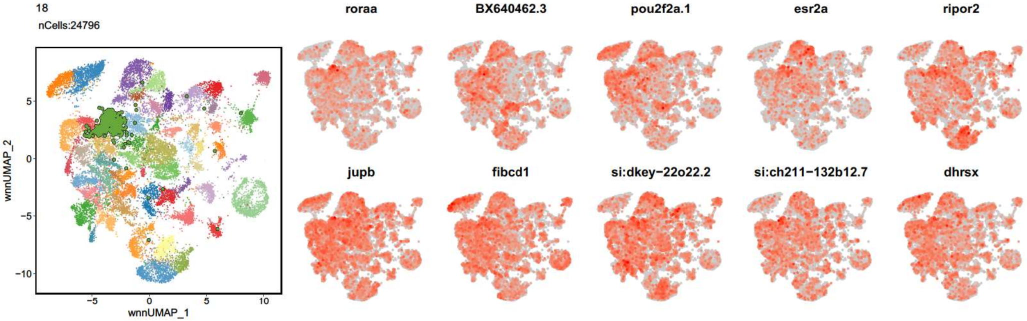

18
nCells:24796
wnnUMAP_2
5
0
−5
−10
−5
0
5
10
wnnUMAP_1
roraa
BX640462.3
pou2f2a.1
esr2a
ripor2
jupb
fibcd1
si:dkey−22o22.2
si:ch211−132b12.7
dhrsx


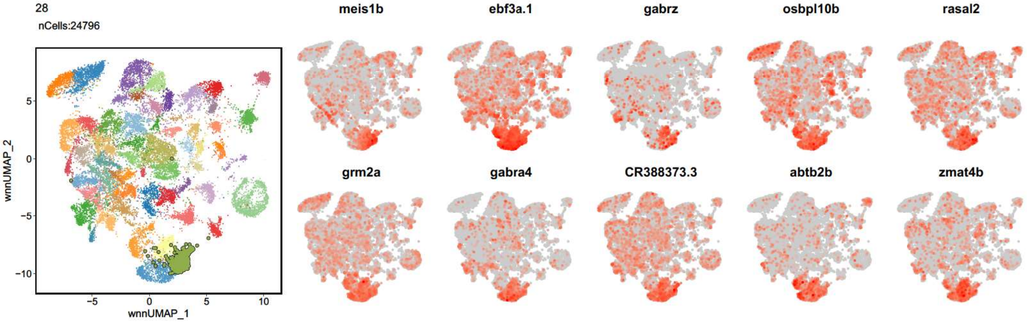

28
nCells:24796
wnnUMAP_2
5
0
−5
−10
−5
0
5
10
wnnUMAP_1
meis1b
ebf3a.1
gabrz
osbpl10b
rasal2
grm2a
gabra4
CR388373.3
abtb2b
zmat4b

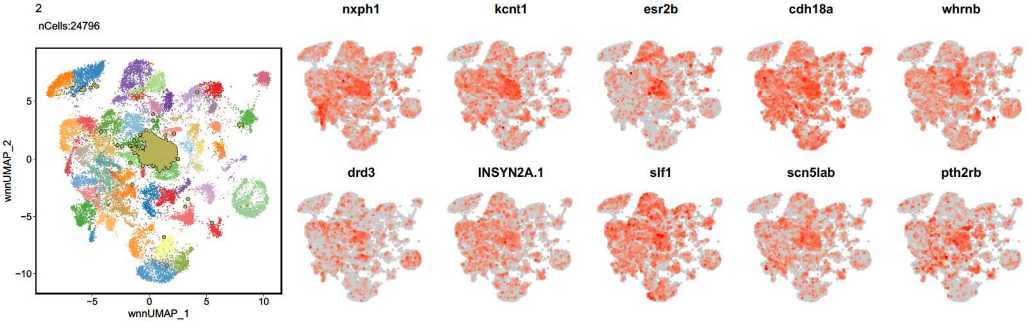

2
nCells:24796
wnnUMAP_2
5
0
−5
−10
−5
0
5
10
wnnUMAP_1
nxph1
kcnt1
esr2b
cdh18a
whrnb
drd3
INSYN2A.1
slf1
scn5lab
pth2rb


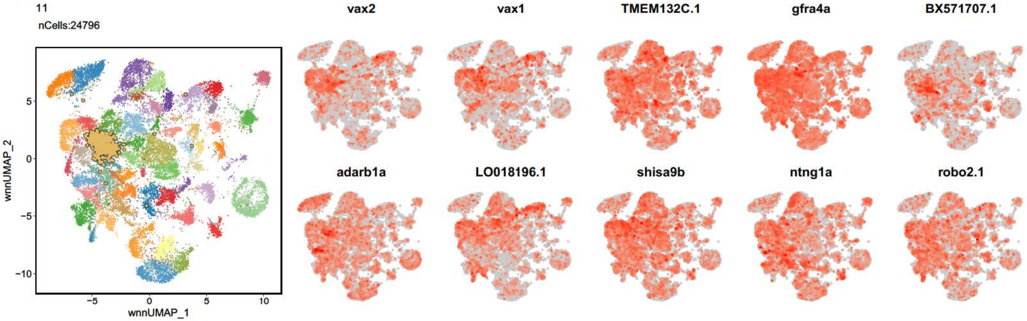

11
nCells:24796
wnnUMAP_2
5
0
−5
−10
−5
0
5
10
wnnUMAP_1
vax2
vax1
TMEM132C.1
gfra4a
BX571707.1
adarb1a
LO018196.1
shisa9b
ntng1a
robo2.1


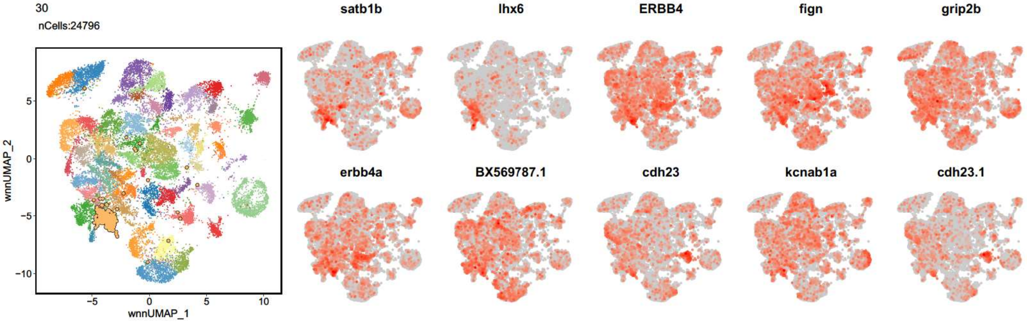

30
nCells:24796
wnnUMAP_2
5
0
−5
−10
−5
0
5
10
wnnUMAP_1
satb1b
lhx6
ERBB4
fign
grip2b
erbb4a
BX569787.1
cdh23
kcnab1a
cdh23.1

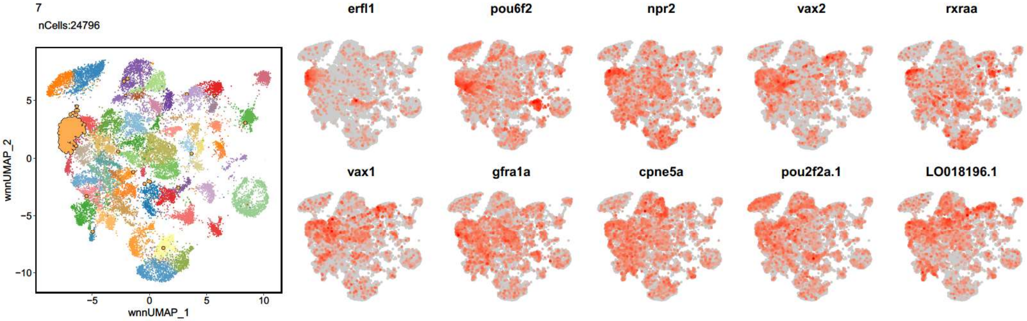

7
nCells:24796
wnnUMAP_2
5
0
−5
−10
−5
0
5
10
wnnUMAP_1
erfl1
pou6f2
npr2
vax2
rxraa
vax1
gfra1a
cpne5a
pou2f2a.1
LO018196.1


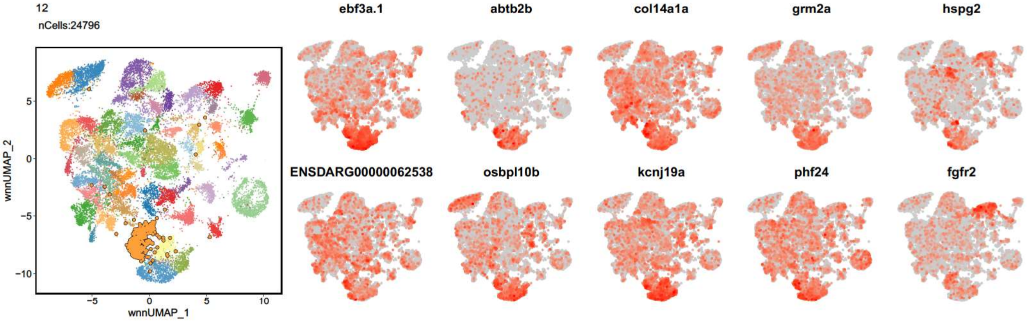

12
nCells:24796
wnnUMAP_2
5
0
−5
−10
−5
0
5
10
wnnUMAP_1
ebf3a.1
abtb2b
col14a1a
grm2a
hspg2
ENSDARG00000062538
osbpl10b
kcnj19a
phf24
fgfr2


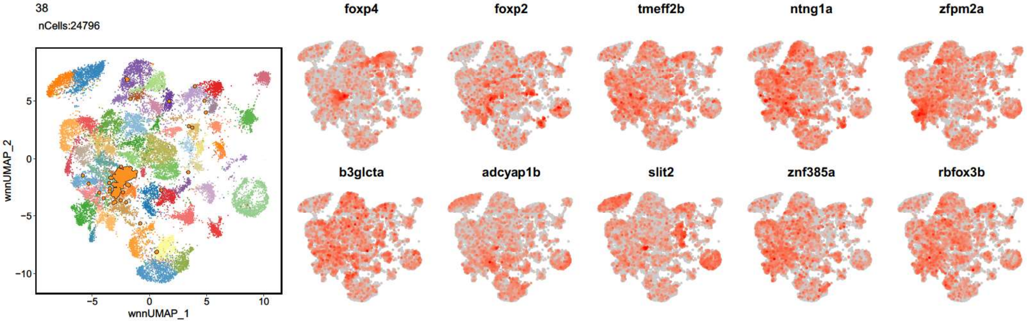

38
nCells:24796
wnnUMAP_2
5
0
−5
−10
−5
0
5
10
wnnUMAP_1
foxp4
foxp2
tmeff2b
ntng1a
zfpm2a
b3glcta
adcyap1b
slit2
znf385a
rbfox3b

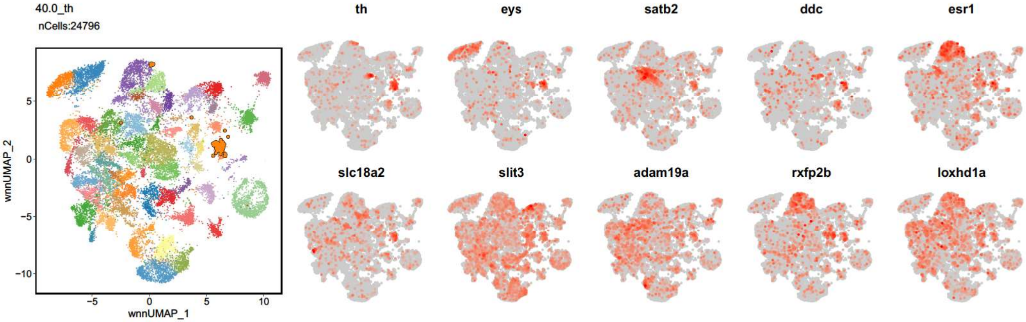

40.0_th
nCells:24796
wnnUMAP_2
5
0
−5
−10
−5
0
5
10
wnnUMAP_1
th
eys
satb2
ddc
esr1
slc18a2
slit3
adam19a
rxfp2b
loxhd1a


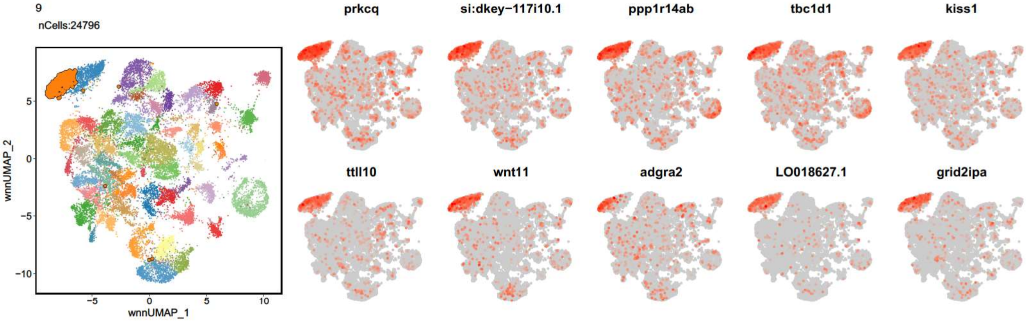

9
nCells:24796
wnnUMAP_2
5
0
−5
−10
−5
0
5
10
wnnUMAP_1
prkcq
si:dkey−117i10.1
ppp1r14ab
tbc1d1
kiss1
ttll10
wnt11
adgra2
LO018627.1
grid2ipa


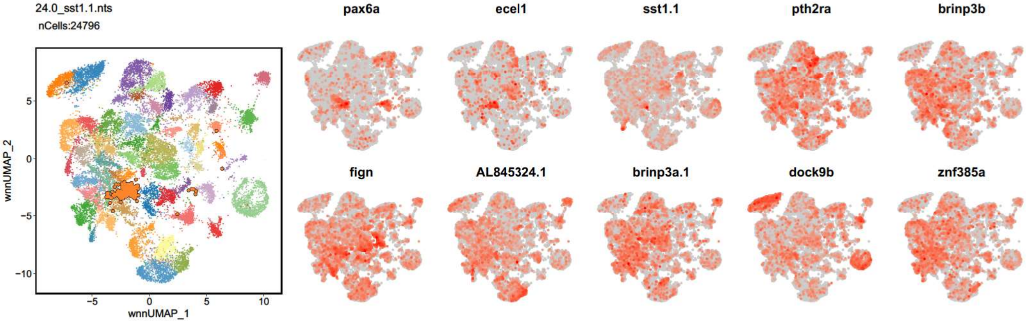

24.0_sst1.1.nts
nCells:24796
wnnUMAP_2
5
0
−5
−10
−5
0
5
10
wnnUMAP_1
pax6a
ecel1
sst1.1
pth2ra
brinp3b
fign
AL845324.1
brinp3a.1
dock9b
znf385a

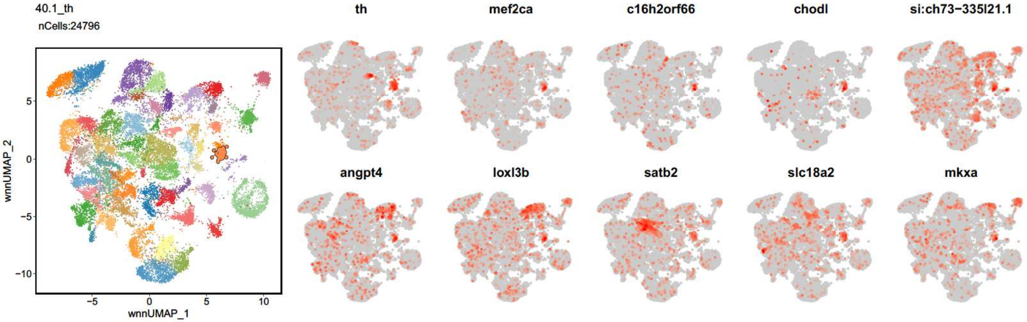

40.1_th
nCells:24796
wnnUMAP_2
5
0
−5
−10
−5
0
5
10
wnnUMAP_1
th
mef2ca
c16h2orf66
chodl
si:ch73−335l21.1
angpt4
loxl3b
satb2
slc18a2
mkxa


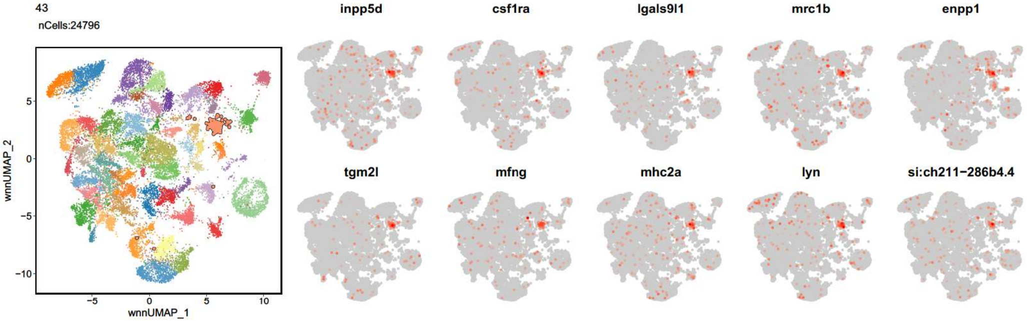

43
nCells:24796
wnnUMAP_2
5
0
−5
−10
−5
0
5
10
wnnUMAP_1
inpp5d
csf1ra
lgals9l1
mrc1b
enpp1
tgm2l
mfng
mhc2a
lyn
si:ch211−286b4.4


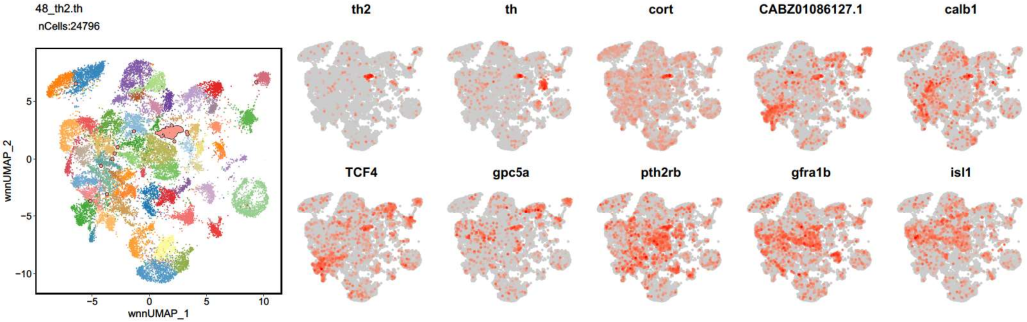

48_th2.th
nCells:24796
wnnUMAP_2
5
0
−5
−10
−5
0
5
10
wnnUMAP_1
th2
th
cort
CABZ01086127.1
calb1
TCF4
gpc5a
pth2rb
gfra1b
isl1

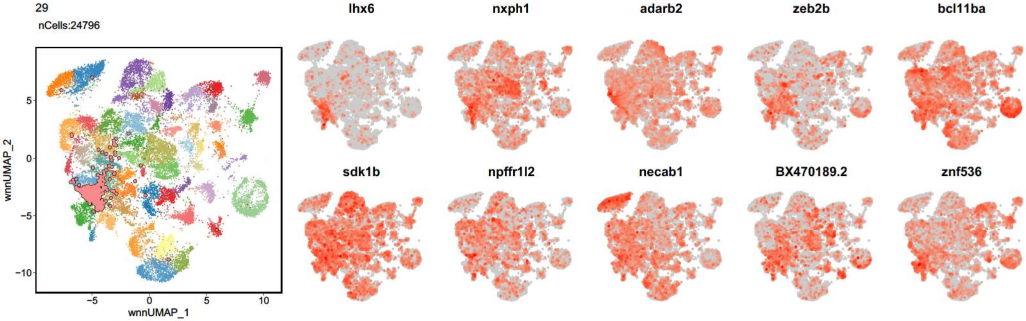

29
nCells:24796
wnnUMAP_2
5
0
−5
−10
−5
0
5
10
wnnUMAP_1
lhx6
nxph1
adarb2
zeb2b
bcl11ba
sdk1b
npffr1l2
necab1
BX470189.2
znf536


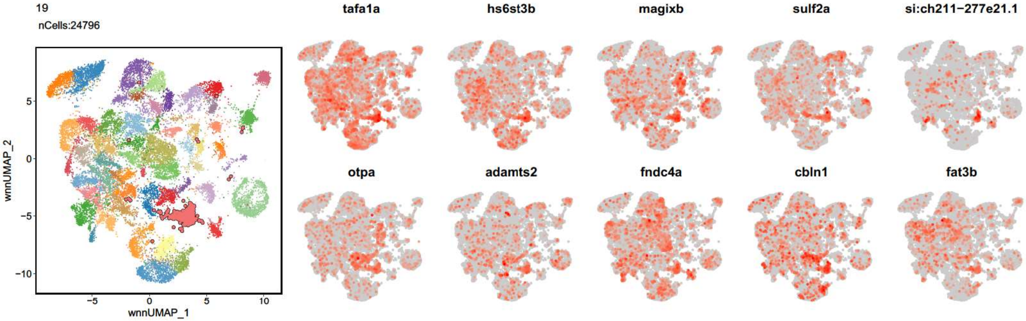

19
nCells:24796
wnnUMAP_2
5
0
−5
−10
−5
0
5
10
wnnUMAP_1
tafa1a
hs6st3b
magixb
sulf2a
si:ch211−277e21.1
otpa
adamts2
fndc4a
cbln1
fat3b


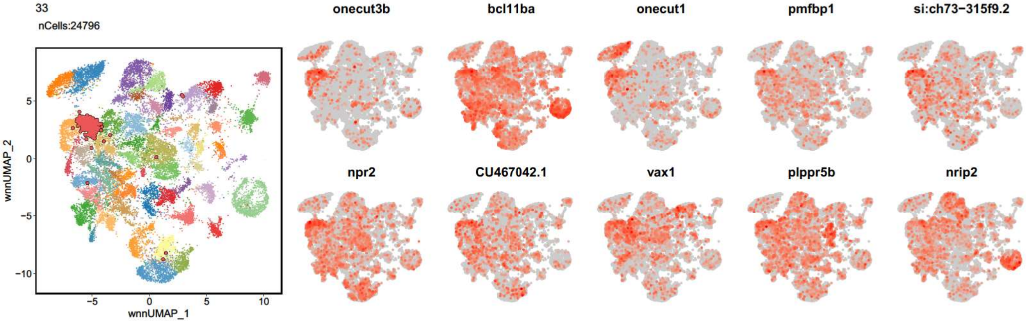

33
nCells:24796
wnnUMAP_2
5
0
−5
−10
−5
0
5
10
wnnUMAP_1
onecut3b
bcl11ba
onecut1
pmfbp1
si:ch73−315f9.2
npr2
CU467042.1
vax1
plppr5b
nrip2

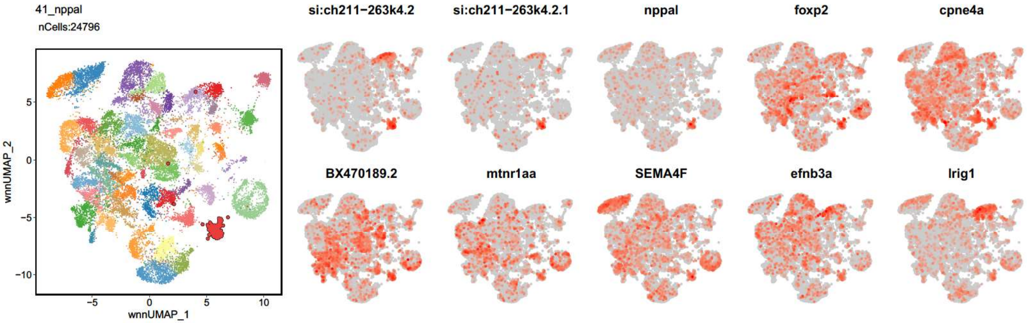

41_nppal
nCells:24796
wnnUMAP_1
wnnUMAP_2
−5 0 5 10
5 0 −5 −10
si:ch211−263k4.2
si:ch211−263k4.2.1
nppal
foxp2
cpne4a
BX470189.2
mtnr1aa
SEMA4F
efnb3a
lrig1


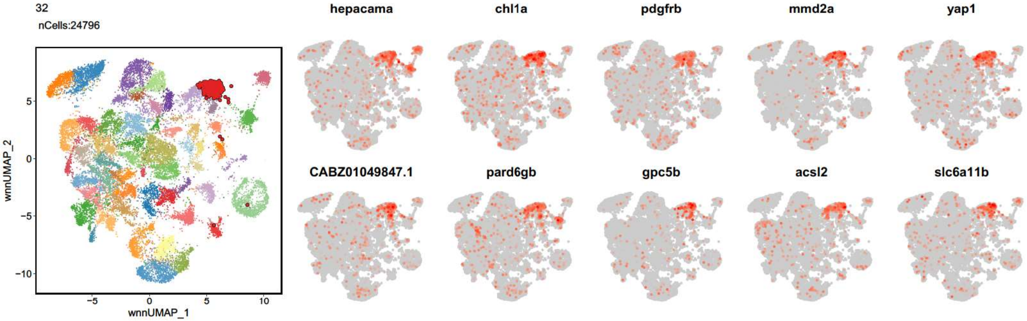

32
nCells:24796
wnnUMAP_1
wnnUMAP_2
−5 0 5 10
5 0 −5 −10
hepacama
chl1a
pdgfrb
mmd2a
yap1
CABZ01049847.1
pard6gb
gpc5b
acsl2
slc6a11b


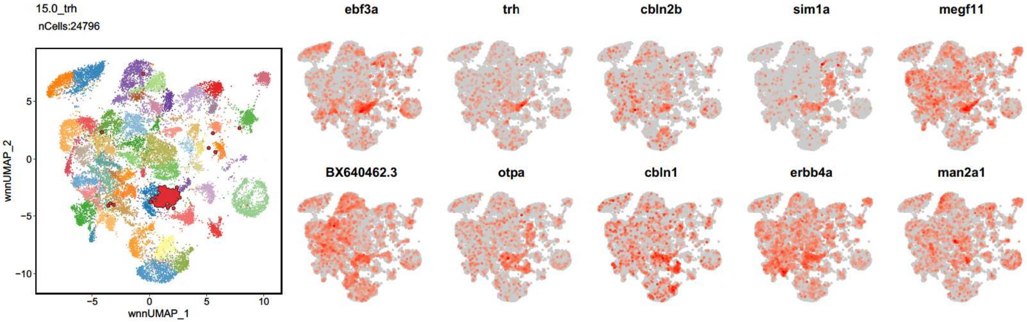

15.0_trh
nCells:24796
wnnUMAP_1
wnnUMAP_2
−5 0 5 10
5 0 −5 −10
ebf3a
trh
cbln2b
sim1a
megf11
BX640462.3
otpa
cbln1
erbb4a
man2a1

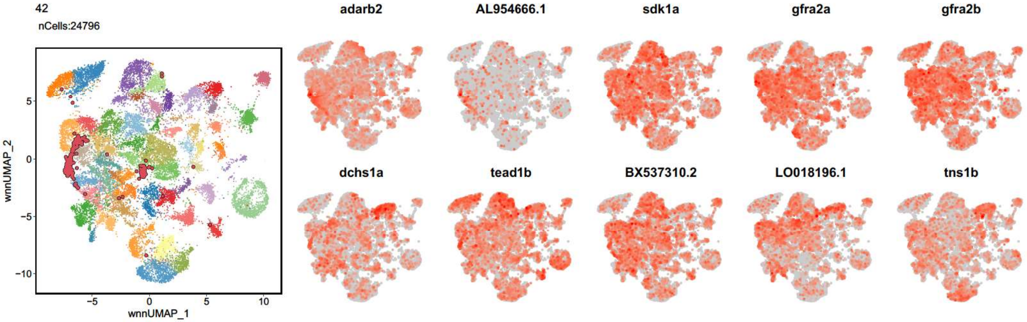

42
nCells:24796
wnnUMAP_2
5
0
−5
−10
−5
0
5
10
wnnUMAP_1
adarb2
AL954666.1
sdk1a
gfra2a
gfra2b
dchs1a
tead1b
BX537310.2
LO018196.1
tns1b


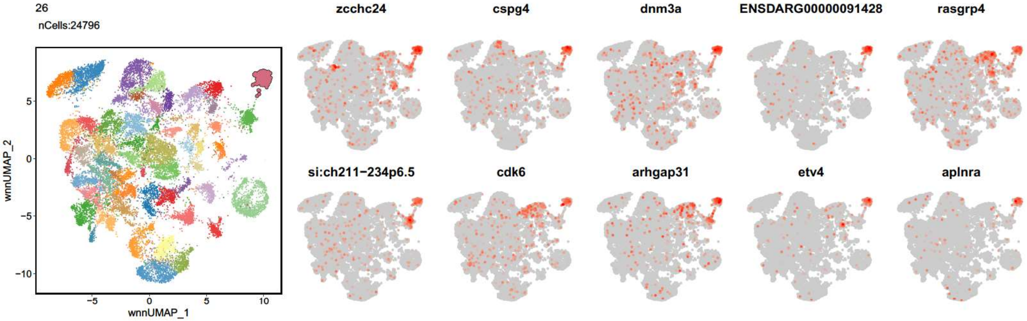

26
nCells:24796
wnnUMAP_2
5
0
−5
−10
−5
0
5
10
wnnUMAP_1
zcchc24
cspg4
dnm3a
ENSDARG00000091428
rasgrp4
si:ch211−234p6.5
cdk6
arhgap31
etv4
aplnra


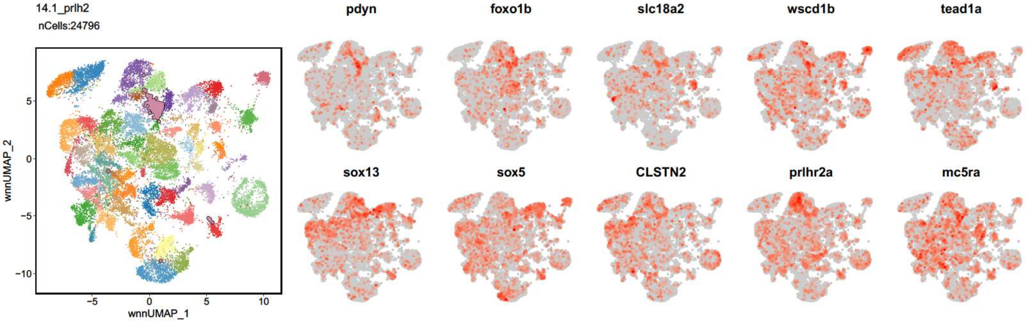

14.1_prlh2
nCells:24796
wnnUMAP_2
5
0
−5
−10
−5
0
5
10
wnnUMAP_1
pdyn
foxo1b
slc18a2
wscd1b
tead1a
sox13
sox5
CLSTN2
prlhr2a
mc5ra

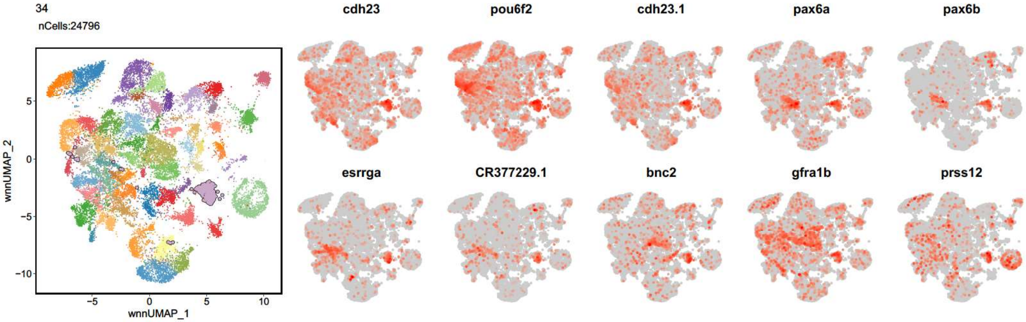

34
nCells:24796
wnnUMAP_2
5
0
−5
−10
−5
0
5
10
wnnUMAP_1
cdh23
pou6f2
cdh23.1
pax6a
pax6b
esrrga
CR377229.1
bnc2
gfra1b
prss12


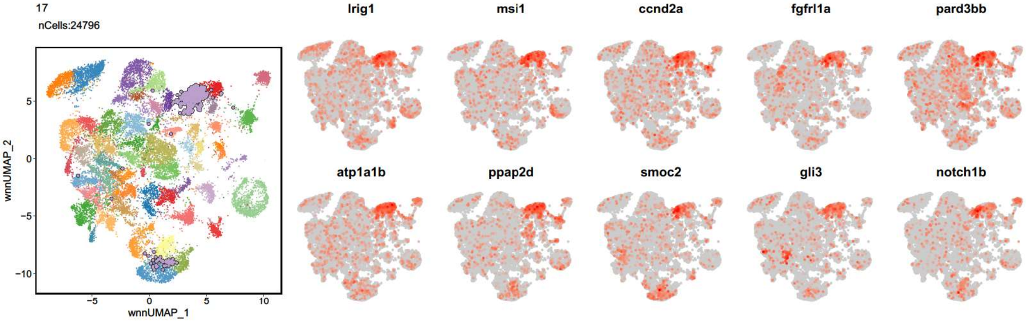

17
nCells:24796
wnnUMAP_2
5
0
−5
−10
−5
0
5
10
wnnUMAP_1
lrig1
msi1
ccnd2a
fgfrl1a
pard3bb
atp1a1b
ppap2d
smoc2
gli3
notch1b


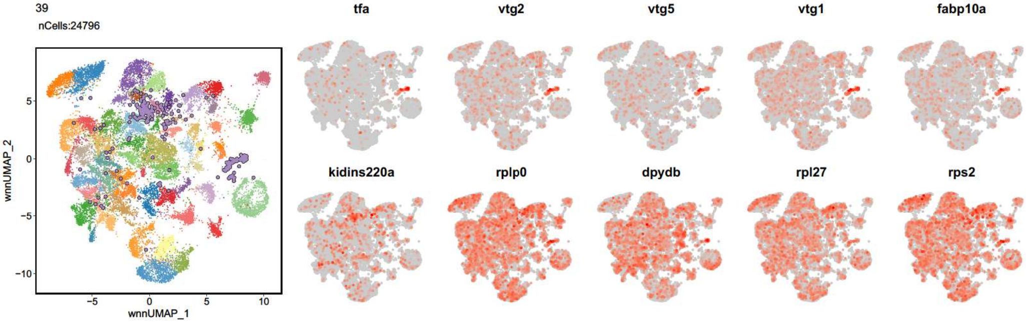

39
nCells:24796
wnnUMAP_2
5
0
−5
−10
−5
0
5
10
wnnUMAP_1
tfa
vtg2
vtg5
vtg1
fabp10a
kidins220a
rplp0
dpydb
rpl27
rps2

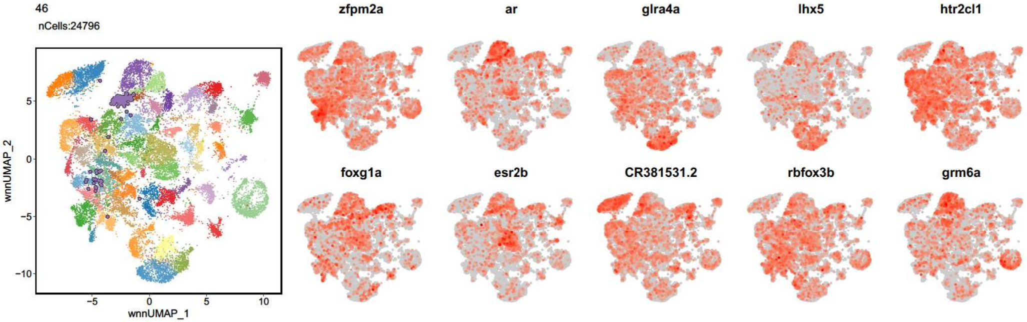

46
nCells:24796
wnnUMAP_2
5
0
−5
−10
−5
0
5
10
wnnUMAP_1
zfpm2a
ar
glra4a
lhx5
htr2cl1
foxg1a
esr2b
CR381531.2
rbfox3b
grm6a


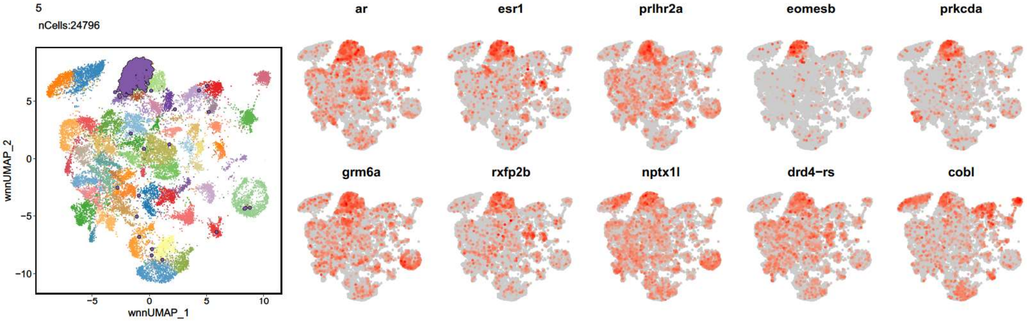

5
nCells:24796
wnnUMAP_2
5
0
−5
−10
−5
0
5
10
wnnUMAP_1
ar
esr1
prlhr2a
eomesb
prkcda
grm6a
rxfp2b
nptx1l
drd4−rs
cobl


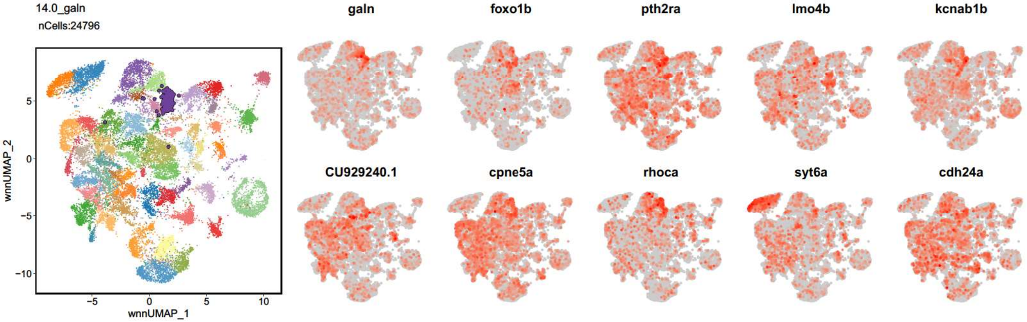

14.0_galn
nCells:24796
wnnUMAP_2
5
0
−5
−10
−5
0
5
10
wnnUMAP_1
galn
foxo1b
pth2ra
lmo4b
kcnab1b
CU929240.1
cpne5a
rhoca
syt6a
cdh24a

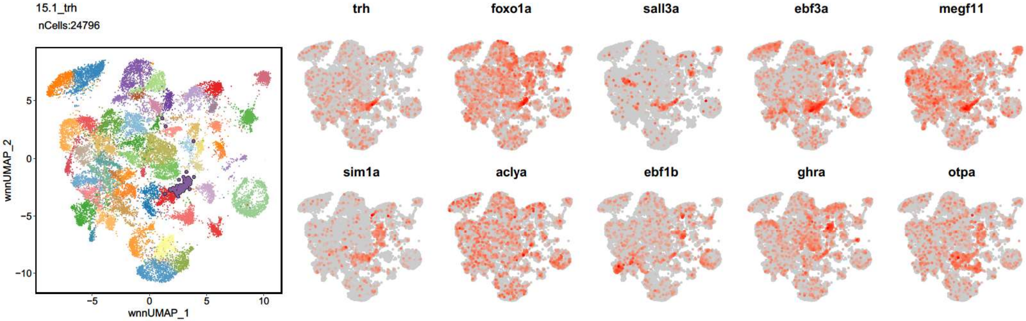

15.1_trh
nCells:24796
wnnUMAP_2
5
0
−5
−10
−5
0
5
10
wnnUMAP_1
trh
foxo1a
sall3a
ebf3a
megf11
sim1a
aclya
ebf1b
ghra
otpa


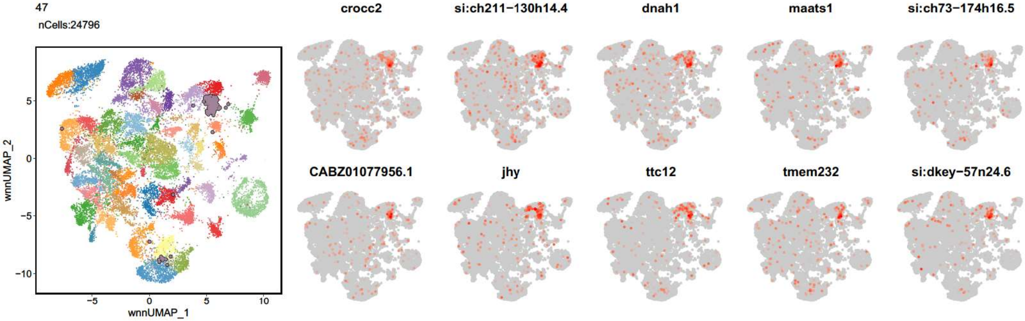

47
nCells:24796
wnnUMAP_2
5
0
−5
−10
−5
0
5
10
wnnUMAP_1
crocc2
si:ch211−130h14.4
dnah1
maats1
si:ch73−174h16.5
CABZ01077956.1
jhy
ttc12
tmem232
si:dkey−57n24.6


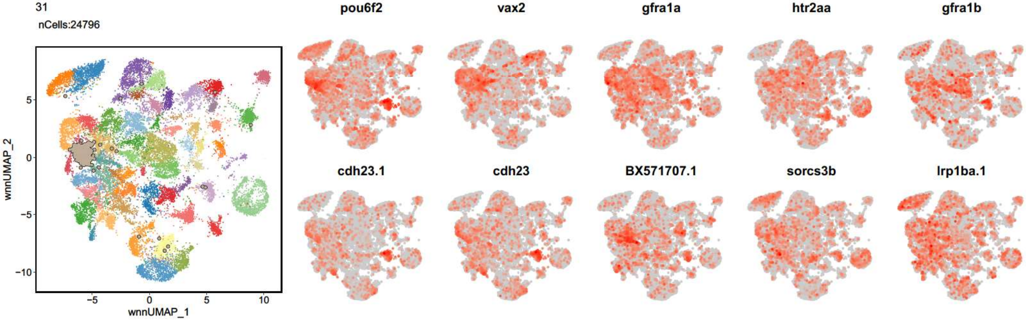

31
nCells:24796
wnnUMAP_2
5
0
−5
−10
−5
0
5
10
wnnUMAP_1
pou6f2
vax2
gfra1a
htr2aa
gfra1b
cdh23.1
cdh23
BX571707.1
sorcs3b
lrp1ba.1

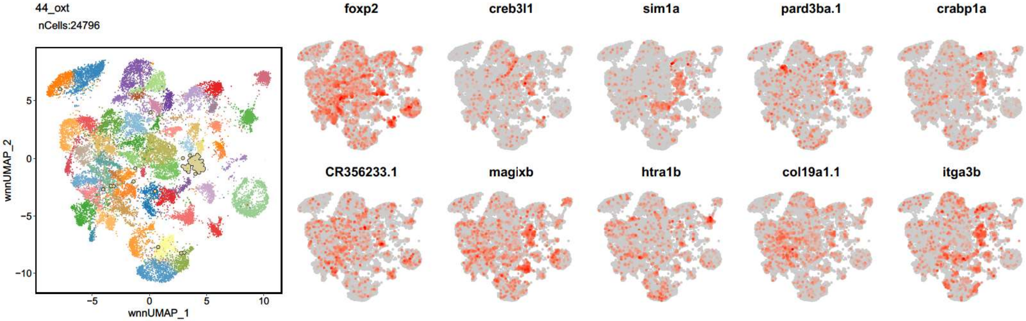

44_oxt
nCells:24796
wnnUMAP_2
5
0
−5
−10
−5
0
5
10
wnnUMAP_1
foxp2
creb3l1
sim1a
pard3ba.1
crabp1a
CR356233.1
magixb
htra1b
col19a1.1
itga3b


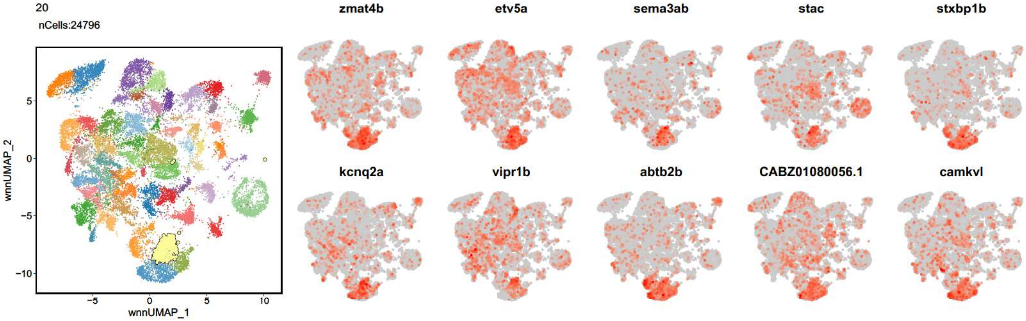

20
nCells:24796
wnnUMAP_2
5
0
−5
−10
−5
0
5
10
wnnUMAP_1
zmat4b
etv5a
sema3ab
stac
stxbp1b
kcnq2a
vipr1b
abtb2b
CABZ01080056.1
camkvl


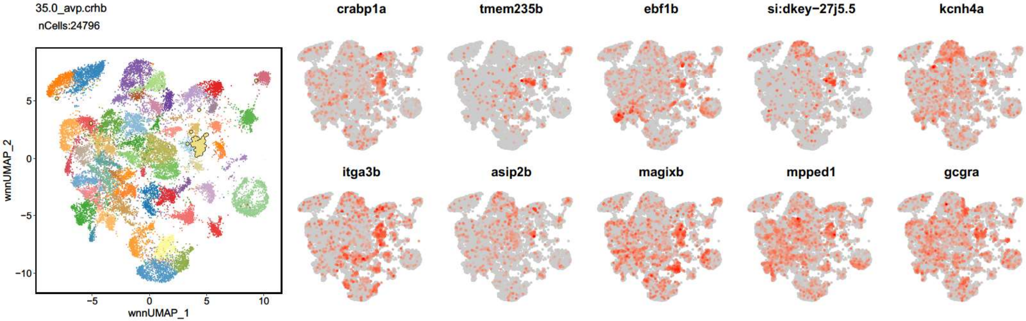

35.0_avp.crhb
nCells:24796
wnnUMAP_2
5
0
−5
−10
−5
0
5
10
wnnUMAP_1
crabp1a
tmem235b
ebf1b
si:dkey−27j5.5
kcnh4a
itga3b
asip2b
magixb
mpped1
gcgra

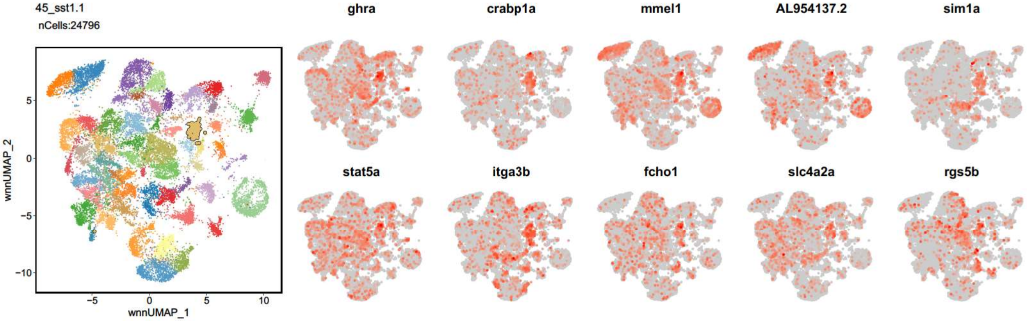

45_sst1.1
nCells:24796
wnnUMAP_2
5
0
−5
−10
−5
0
5
10
wnnUMAP_1
ghra
crabp1a
mmel1
AL954137.2
sim1a
stat5a
itga3b
fcho1
slc4a2a
rgs5b


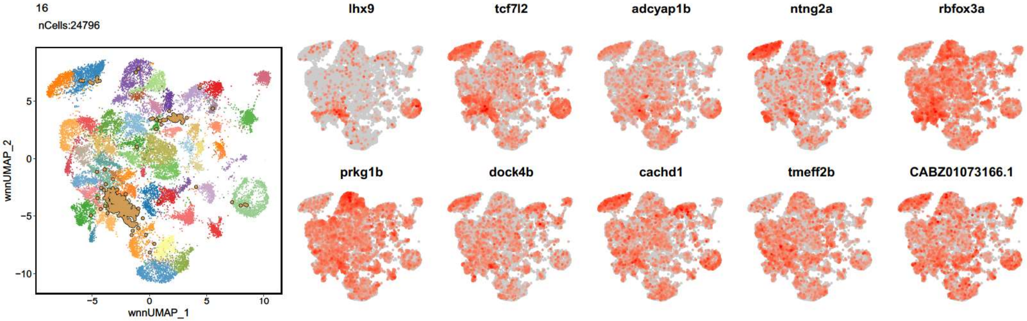

16
nCells:24796
wnnUMAP_2
5
0
−5
−10
−5
0
5
10
wnnUMAP_1
lhx9
tcf7l2
adcyap1b
ntng2a
rbfox3a
prkg1b
dock4b
cachd1
tmeff2b
CABZ01073166.1


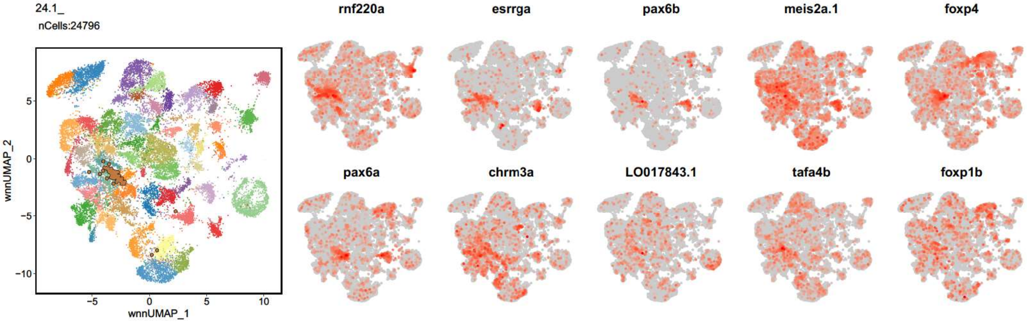

24.1_
nCells:24796
wnnUMAP_2
5
0
−5
−10
−5
0
5
10
wnnUMAP_1
rnf220a
esrrga
pax6b
meis2a.1
foxp4
pax6a
chrm3a
LO017843.1
tafa4b
foxp1b

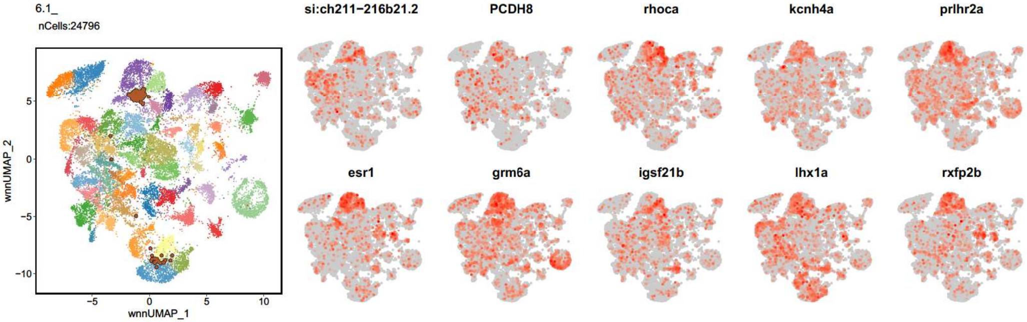

6.1_
nCells:24796
wnnUMAP_2
5
0
−5
−10
−5
0
5
10
wnnUMAP_1
si:ch211−216b21.2
PCDH8
rhoca
kcnh4a
prlhr2a
esr1
grm6a
igsf21b
lhx1a
rxfp2b
