## Supplementary material for "Developmental glucocorticoid excess latently sensitises preoptic neuroendocrine subpopulations to acute stress in adulthood": Supplementary_Data_2_ATAC_marker_coverage_plots.pdf

Coverage plots of chromatin accessibility at marker loci

Choi et al. Developmental glucocorticoid excess latently sensitises preoptic neuroendocrine

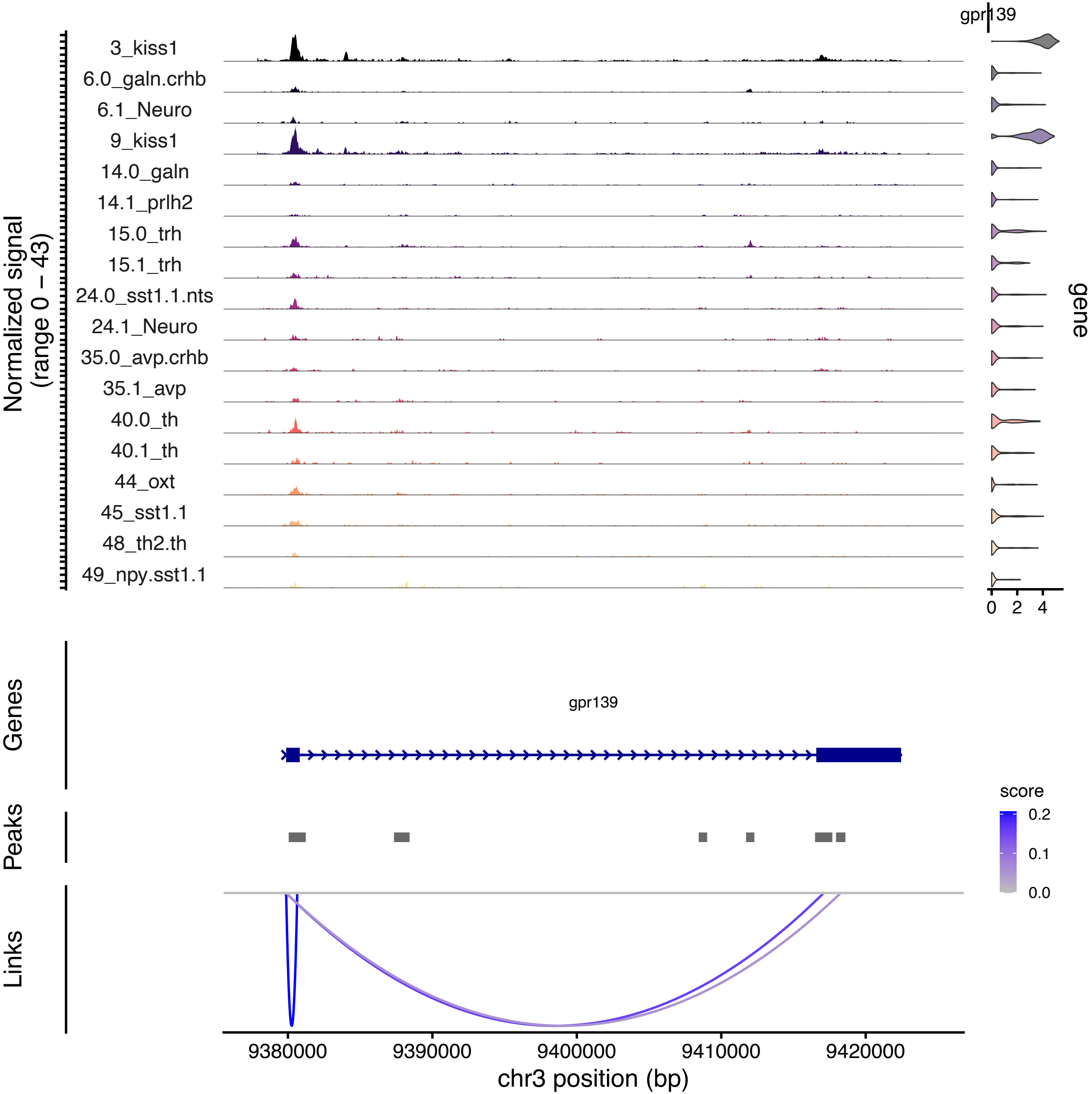

Normalized signal
(range 0 – 43)
3_kiss1
6.0_galn.crhb
6.1_Neuro
9_kiss1
14.0_galn
14.1_prlh2
15.0_trh
15.1_trh
24.0_sst1.1.nts
24.1_Neuro
35.0_avp.crhb
35.1_avp
40.0_th
40.1_th
44_oxt
45_sst1.1
48_th2.th
49_npy.sst1.1
gpr139
gene
0 2 4
Genes
gpr139
Peaks
Links
score
0.2
0.1
0.0
9380000 9390000 9400000 9410000 9420000
chr3 position (bp)

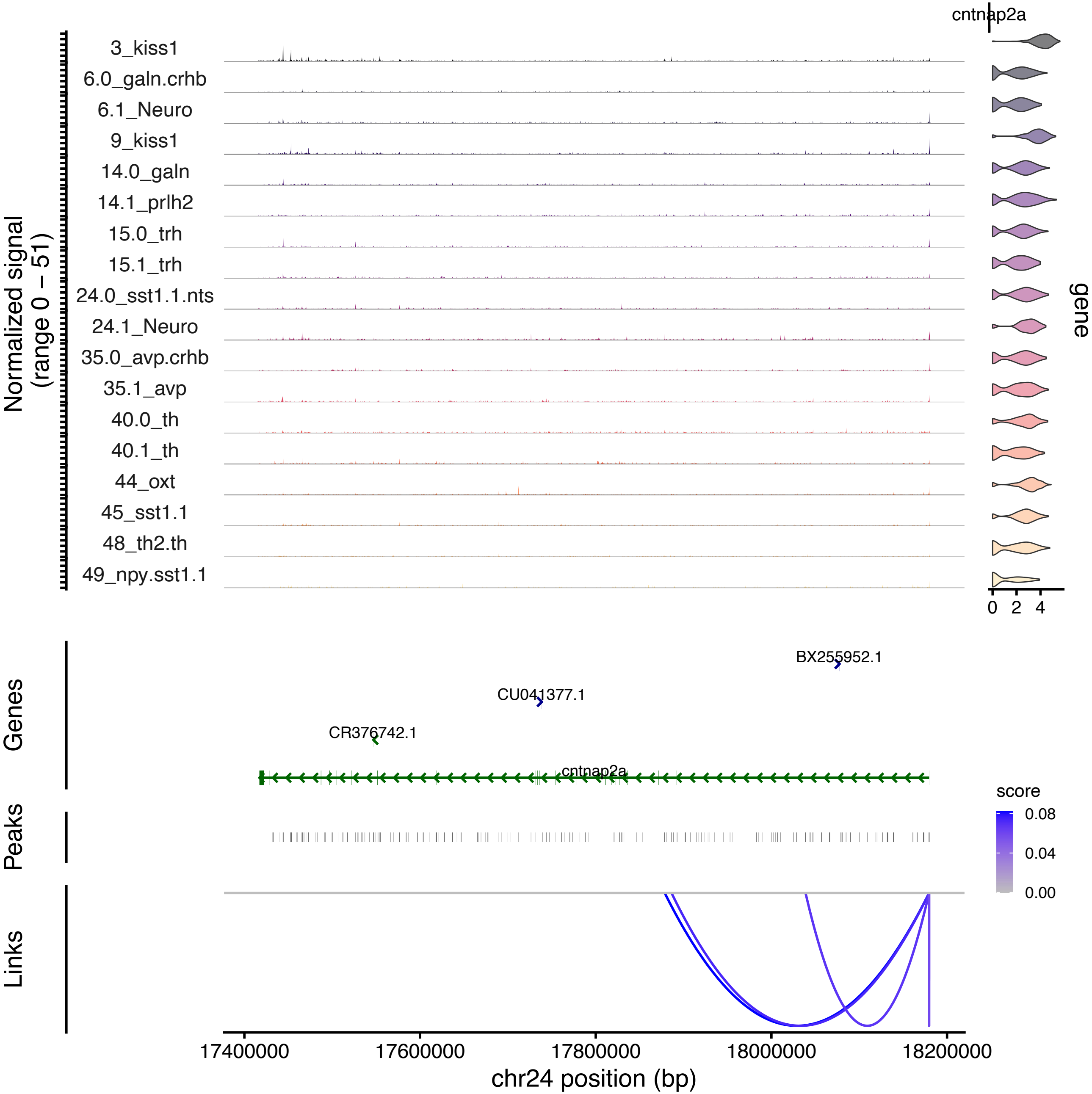

cntnap2a
Normalized signal
(range 0 – 51)
3_kiss1
6.0_galn.crhb
6.1_Neuro
9_kiss1
14.0_galn
14.1_prlh2
15.0_trh
15.1_trh
24.0_sst1.1.nts
24.1_Neuro
35.0_avp.crhb
35.1_avp
40.0_th
40.1_th
44_oxt
45_sst1.1
48_th2.th
49_npy.sst1.1
gene
0 2 4
Genes
BX255952.1
CU041377.1
CR376742.1
cntnap2a
Peaks
score
0.08
0.04
0.00
Links
17400000
17600000
17800000
18000000
18200000
chr24 position (bp)

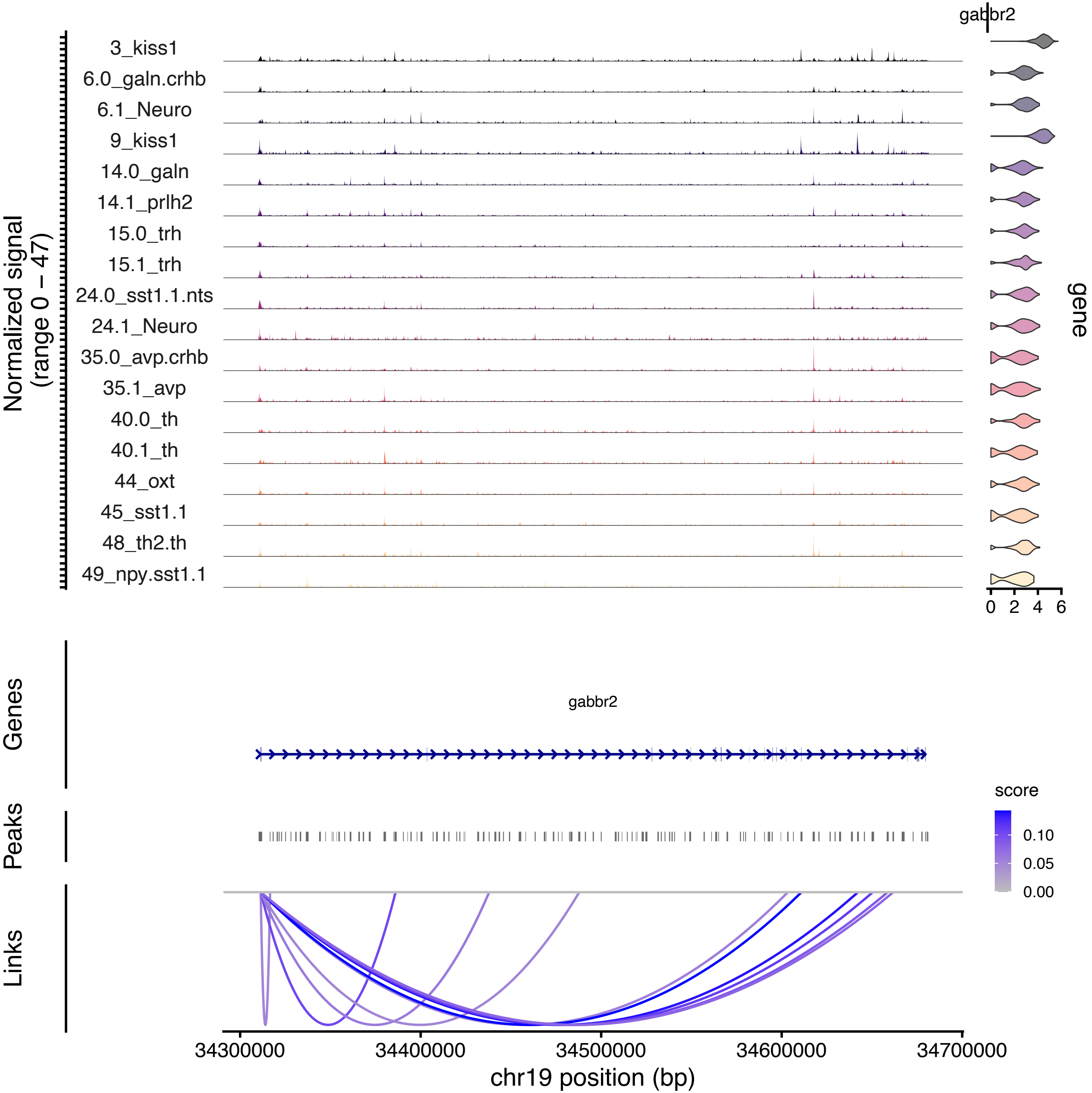

gabbr2
Normalized signal
(range 0 – 47)
3_kiss1
6.0_galn.crhb
6.1_Neuro
9_kiss1
14.0_galn
14.1_prlh2
15.0_trh
15.1_trh
24.0_sst1.1.nts
24.1_Neuro
35.0_avp.crhb
35.1_avp
40.0_th
40.1_th
44_oxt
45_sst1.1
48_th2.th
49_npy.sst1.1
gene
0 2 4 6
Genes
gabbr2
Peaks
score
0.10
0.05
0.00
Links
34300000 34400000 34500000 34600000 34700000
chr19 position (bp)

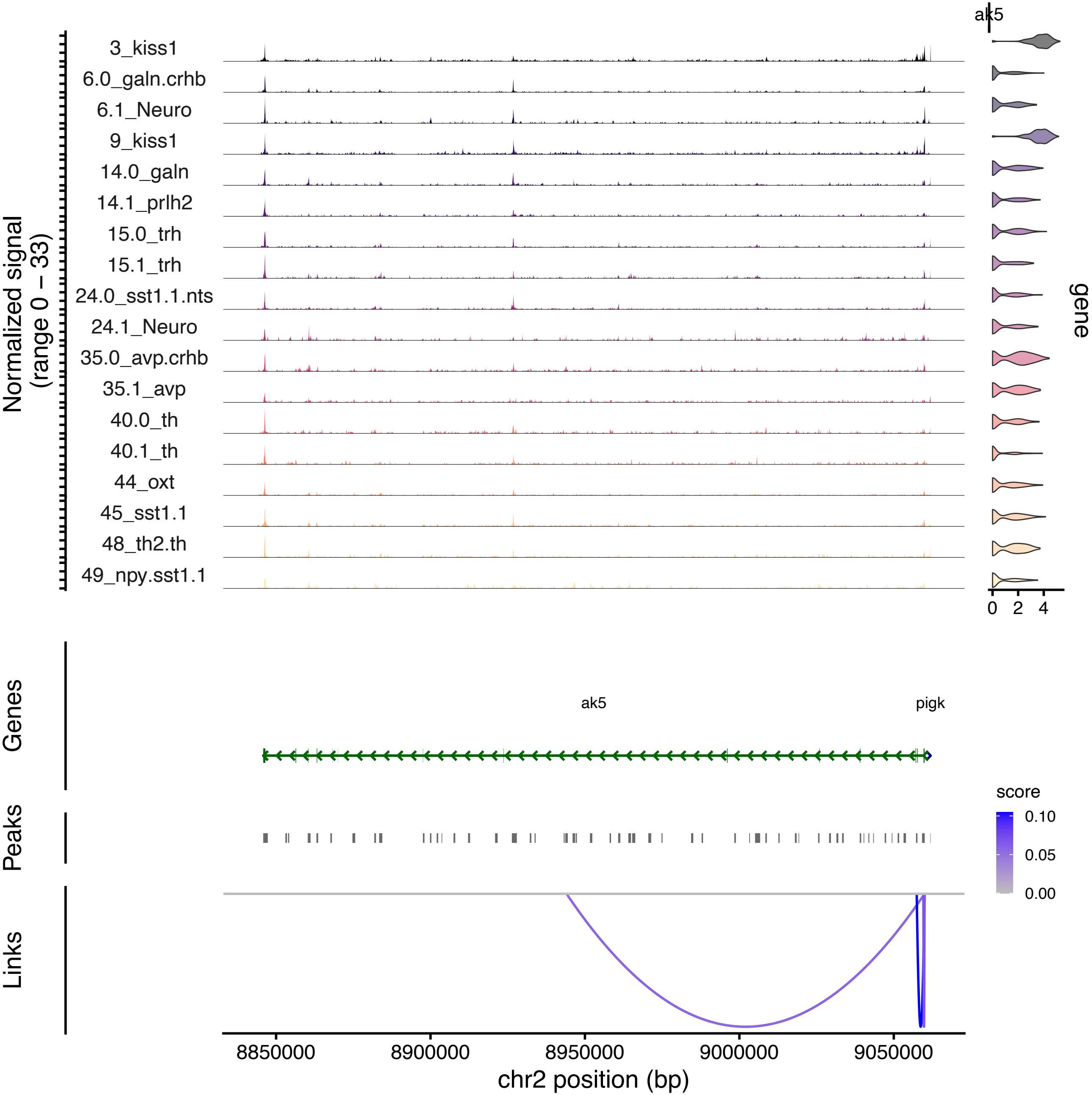

Normalized signal
(range 0 – 33)
3_kiss1
6.0_galn.crhb
6.1_Neuro
9_kiss1
14.0_galn
14.1_prlh2
15.0_trh
15.1_trh
24.0_sst1.1.nts
24.1_Neuro
35.0_avp.crhb
35.1_avp
40.0_th
40.1_th
44_oxt
45_sst1.1
48_th2.th
49_npy.sst1.1
ak5
gene
0 2 4
Genes
ak5
pigk
Peaks
score
0.10
0.05
0.00
Links
8850000 8900000 8950000 9000000 9050000
chr2 position (bp)

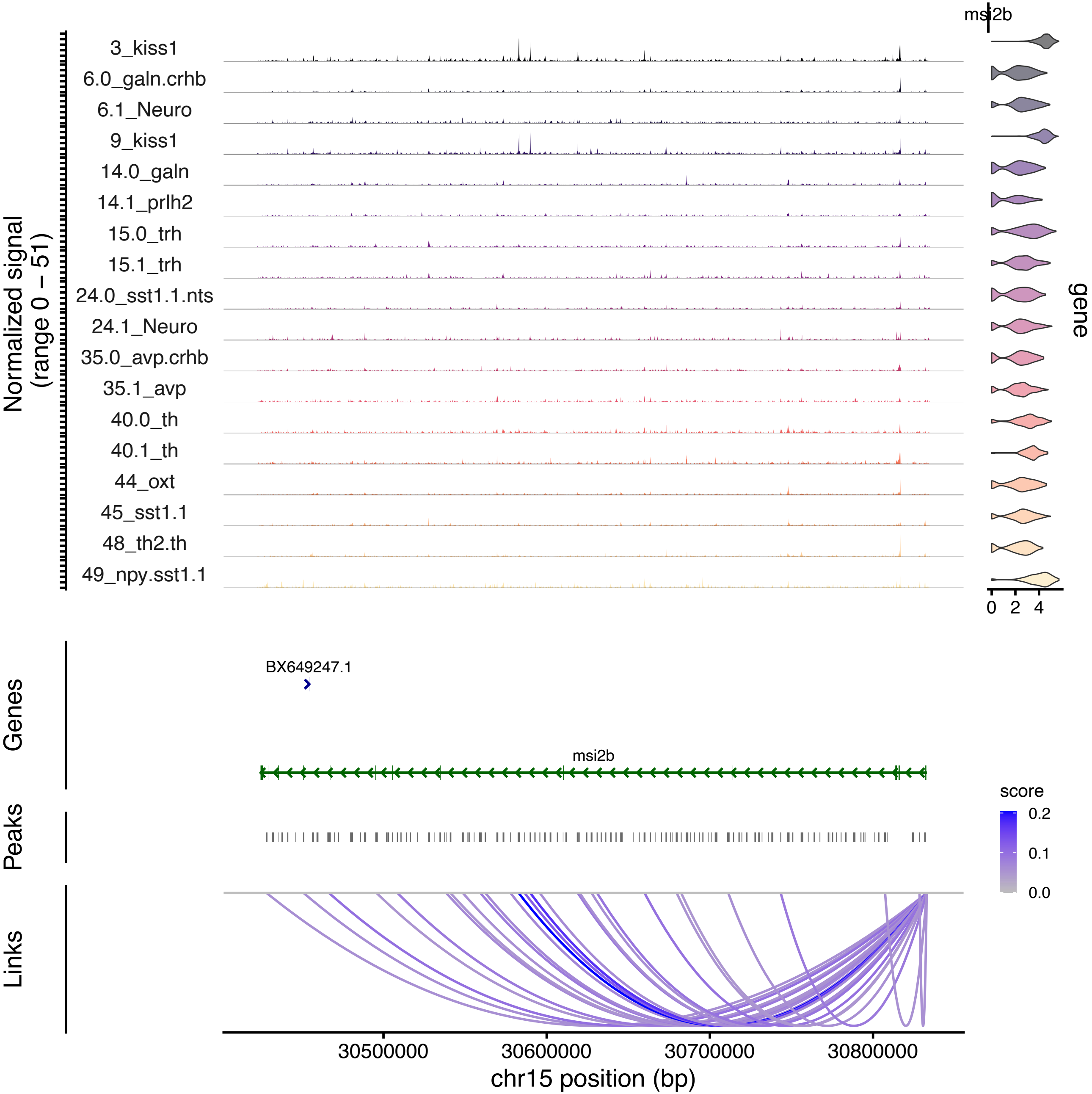

Normalized signal
(range 0 – 51)
3_kiss1
6.0_galn.crhb
6.1_Neuro
9_kiss1
14.0_galn
14.1_prlh2
15.0_trh
15.1_trh
24.0_sst1.1.nts
24.1_Neuro
35.0_avp.crhb
35.1_avp
40.0_th
40.1_th
44_oxt
45_sst1.1
48_th2.th
49_npy.sst1.1
msi2b
gene
0 2 4
Genes
BX649247.1
msi2b
Peaks
Links
score
0.2
0.1
0.0
30500000 30600000 30700000 30800000
chr15 position (bp)

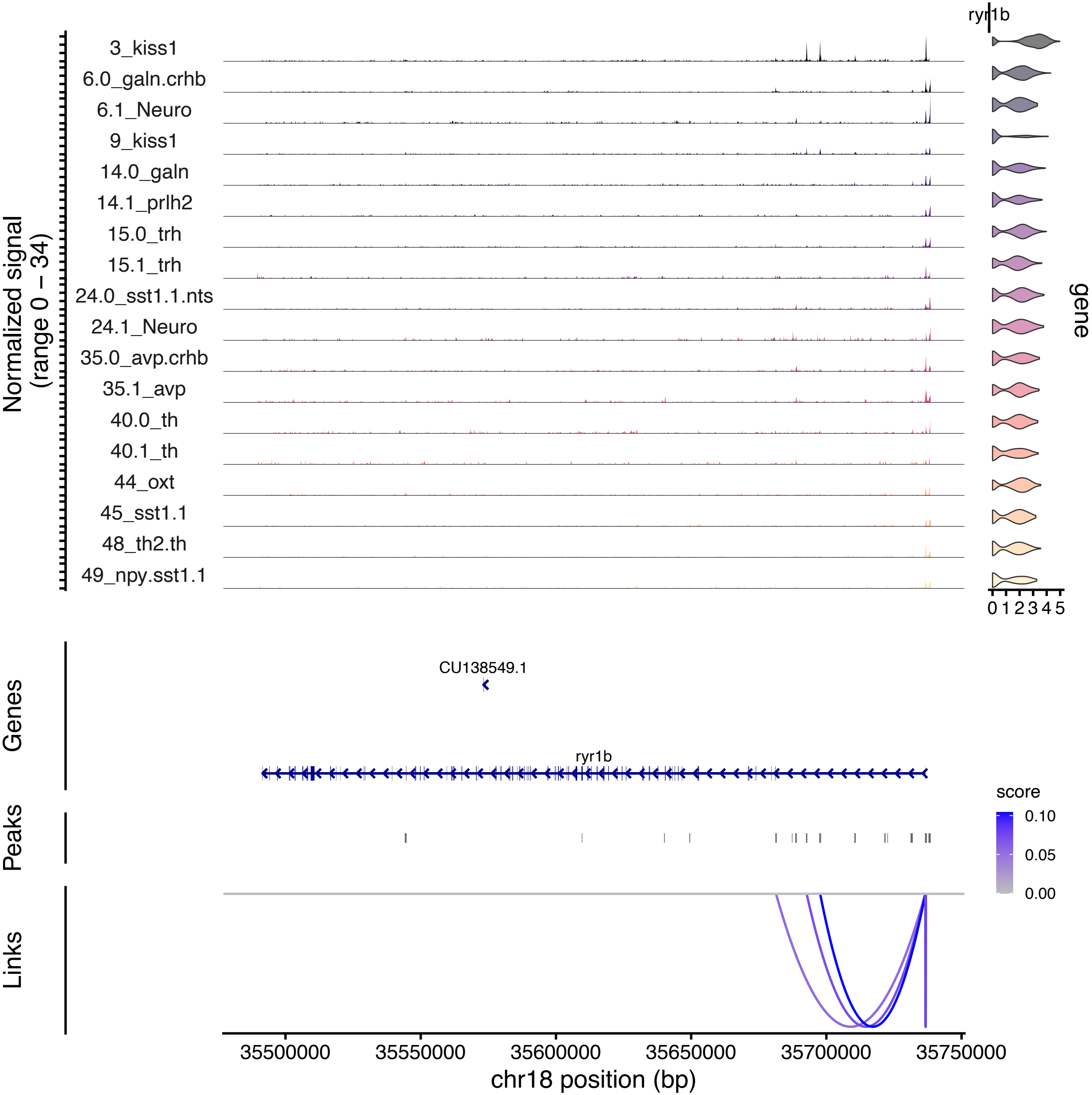

Normalized signal
(range 0 – 34)
3_kiss1
6.0_galn.crhb
6.1_Neuro
9_kiss1
14.0_galn
14.1_prlh2
15.0_trh
15.1_trh
24.0_sst1.1.nts
24.1_Neuro
35.0_avp.crhb
35.1_avp
40.0_th
40.1_th
44_oxt
45_sst1.1
48_th2.th
49_npy.sst1.1
ryr1b
gene
0 1 2 3 4 5
Genes
CU138549.1
ryr1b
Peaks
Links
score
0.10
0.05
0.00
35500000 35550000 35600000 35650000 35700000 35750000
chr18 position (bp)

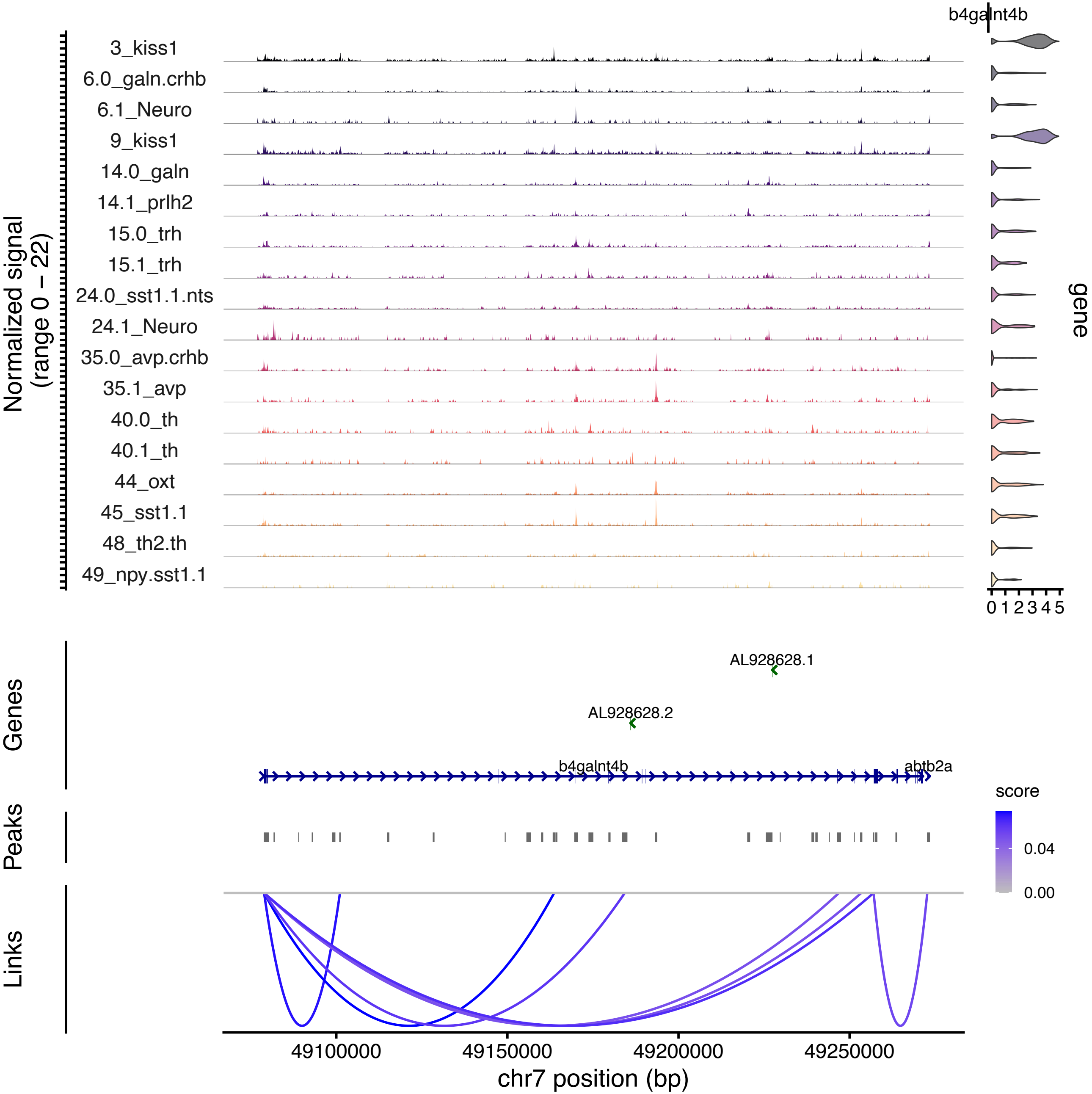

b4galnt4b
Normalized signal
(range 0 – 22)
3_kiss1
6.0_galn.crhb
6.1_Neuro
9_kiss1
14.0_galn
14.1_prlh2
15.0_trh
15.1_trh
24.0_sst1.1.nts
24.1_Neuro
35.0_avp.crhb
35.1_avp
40.0_th
40.1_th
44_oxt
45_sst1.1
48_th2.th
49_npy.sst1.1
gene
0 1 2 3 4 5
Genes
AL928628.1
AL928628.2
b4galnt4b
abtb2a
Peaks
score
0.04
0.00
Links
49100000
49150000
49200000
49250000
chr7 position (bp)

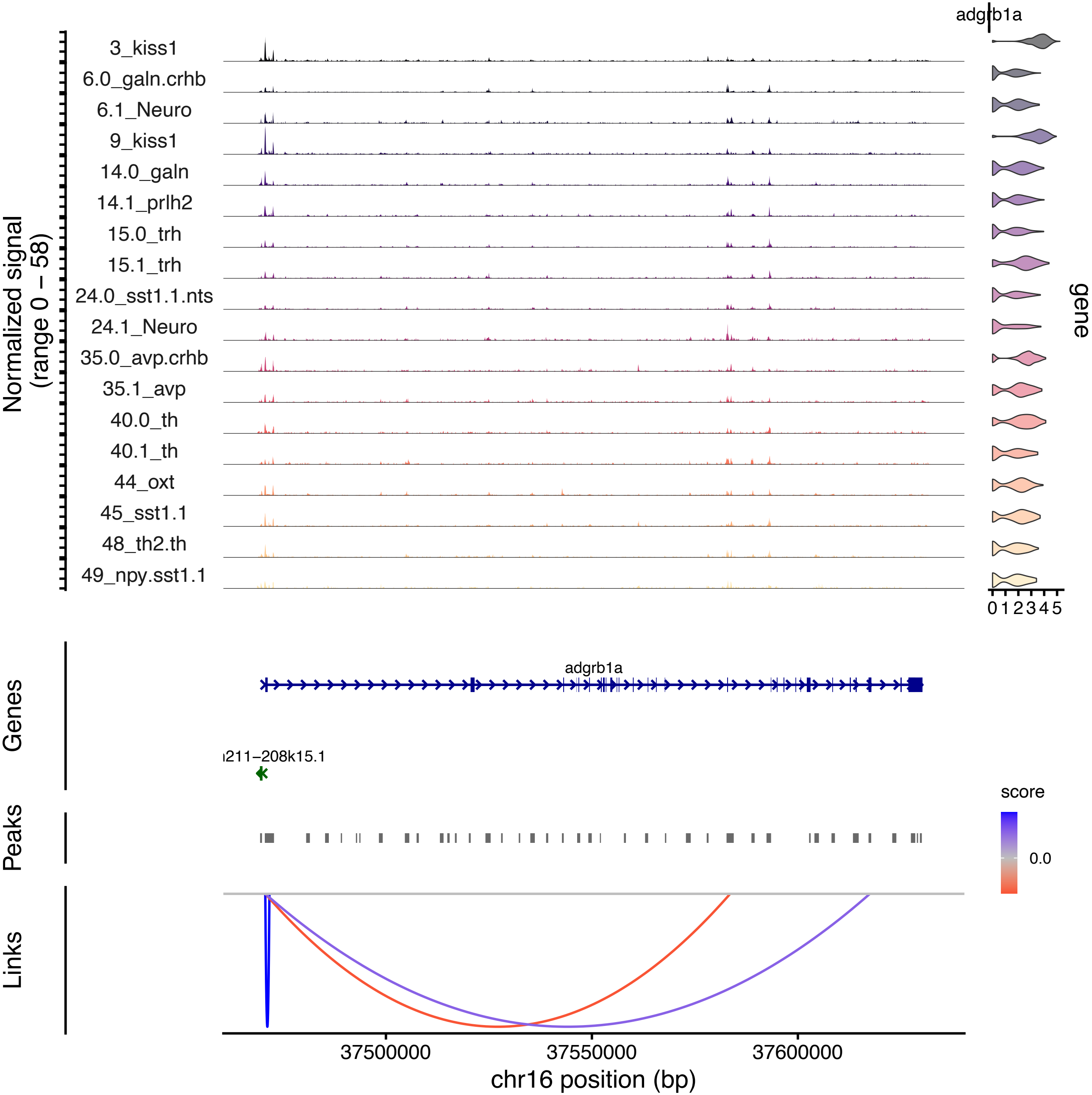

adgrb1a
Normalized signal
(range 0 – 58)
3_kiss1
6.0_galn.crhb
6.1_Neuro
9_kiss1
14.0_galn
14.1_prlh2
15.0_trh
15.1_trh
24.0_sst1.1.nts
24.1_Neuro
35.0_avp.crhb
35.1_avp
40.0_th
40.1_th
44_oxt
45_sst1.1
48_th2.th
49_npy.sst1.1
gene
0 1 2 3 4 5
Genes
adgrb1a
211–208k15.1
Peaks
score
0.0
Links
37500000
37550000
37600000
chr16 position (bp)

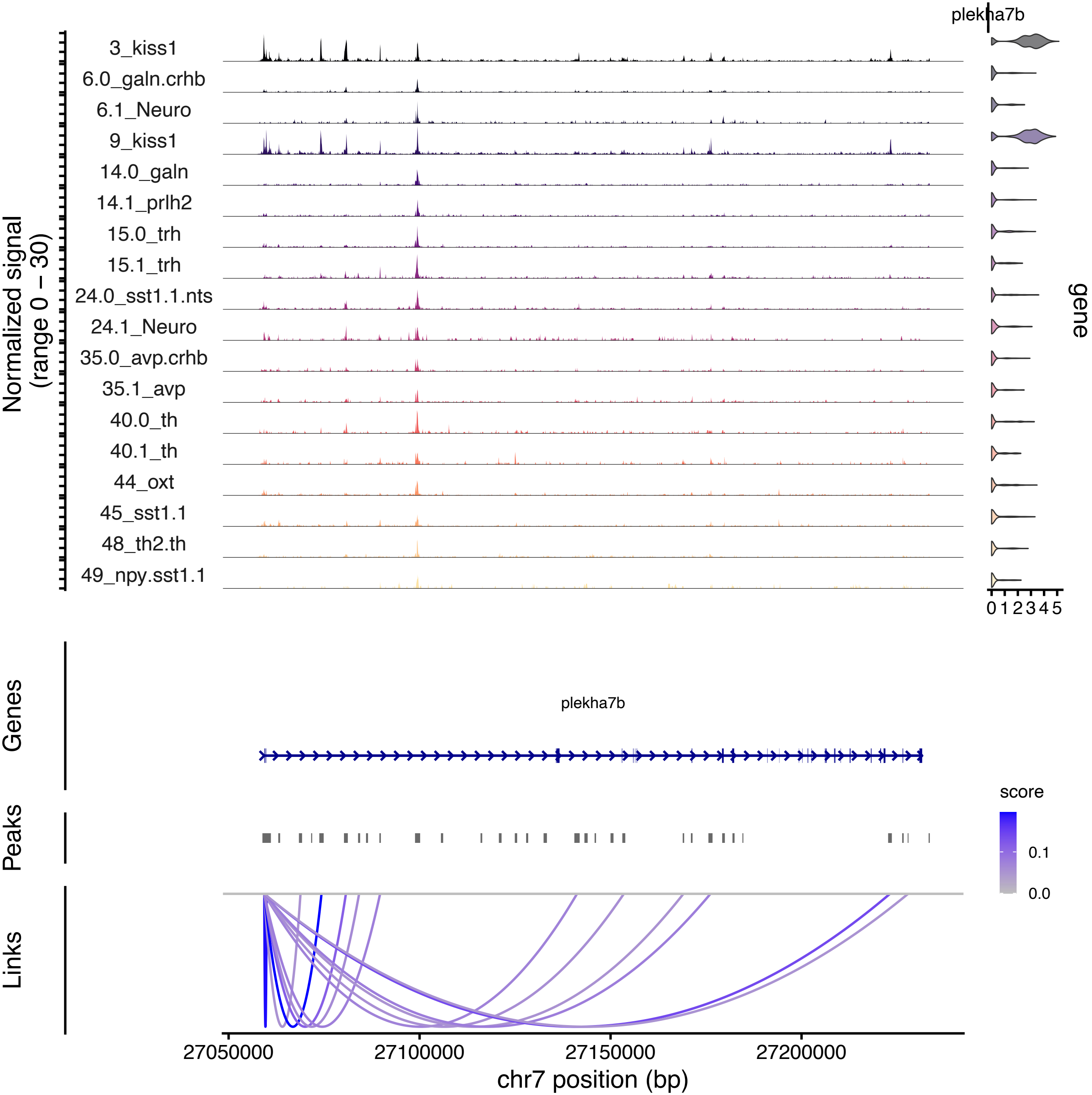

plekha7b
Normalized signal
(range 0 – 30)
3_kiss1
6.0_galn.crhb
6.1_Neuro
9_kiss1
14.0_galn
14.1_prlh2
15.0_trh
15.1_trh
24.0_sst1.1.nts
24.1_Neuro
35.0_avp.crhb
35.1_avp
40.0_th
40.1_th
44_oxt
45_sst1.1
48_th2.th
49_npy.sst1.1
gene
0 1 2 3 4 5
Genes
plekha7b
Peaks
score
0.1
0.0
Links
27050000
27100000
27150000
27200000
chr7 position (bp)

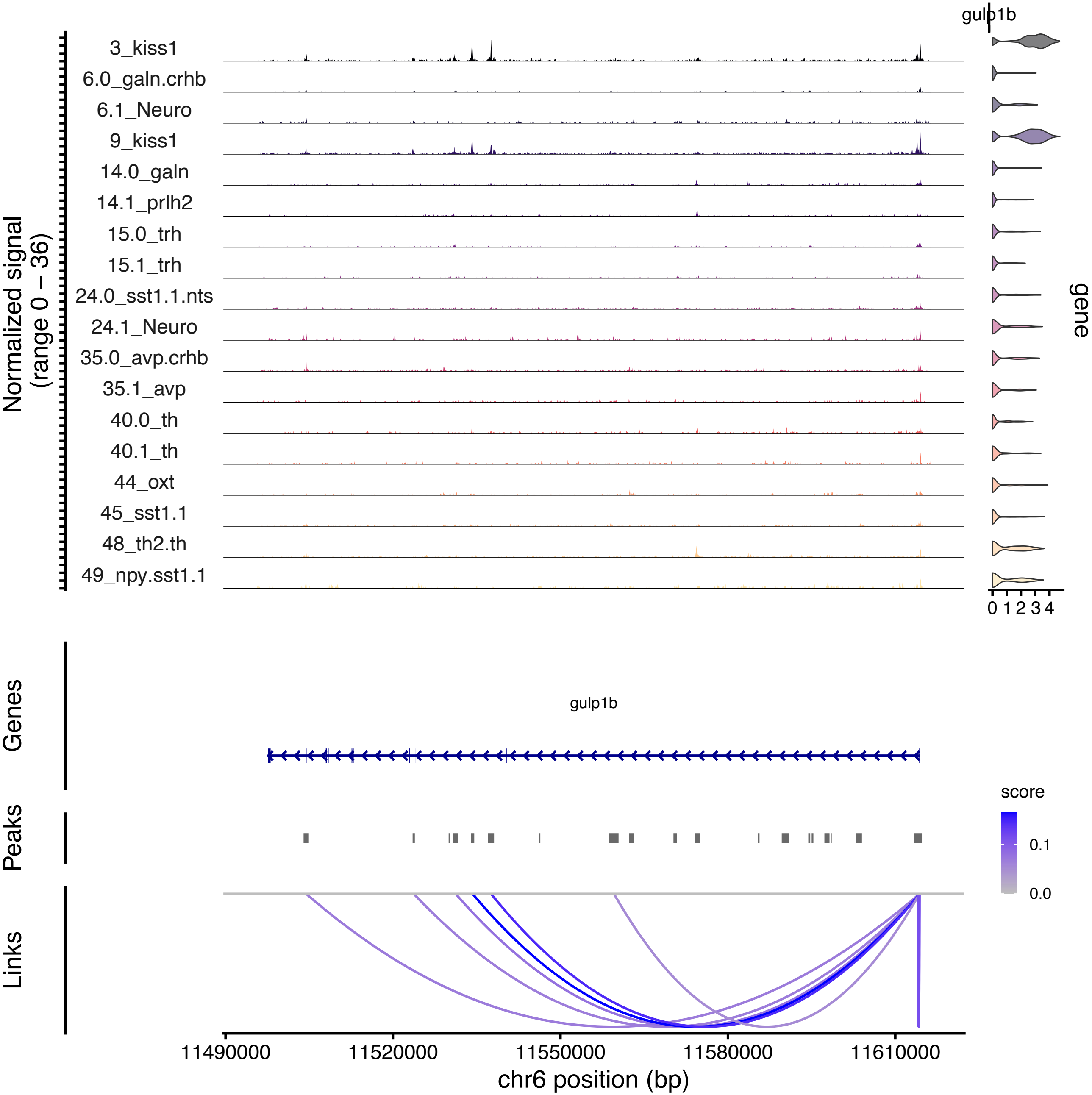

Normalized signal
(range 0 – 36)
3_kiss1
6.0_galn.crhb
6.1_Neuro
9_kiss1
14.0_galn
14.1_prlh2
15.0_trh
15.1_trh
24.0_sst1.1.nts
24.1_Neuro
35.0_avp.crhb
35.1_avp
40.0_th
40.1_th
44_oxt
45_sst1.1
48_th2.th
49_npy.sst1.1
gulp1b
gene
0 1 2 3 4
Genes
gulp1b
Peaks
Links
score
0.1
0.0
11490000
11520000
11550000
11580000
11610000
chr6 position (bp)

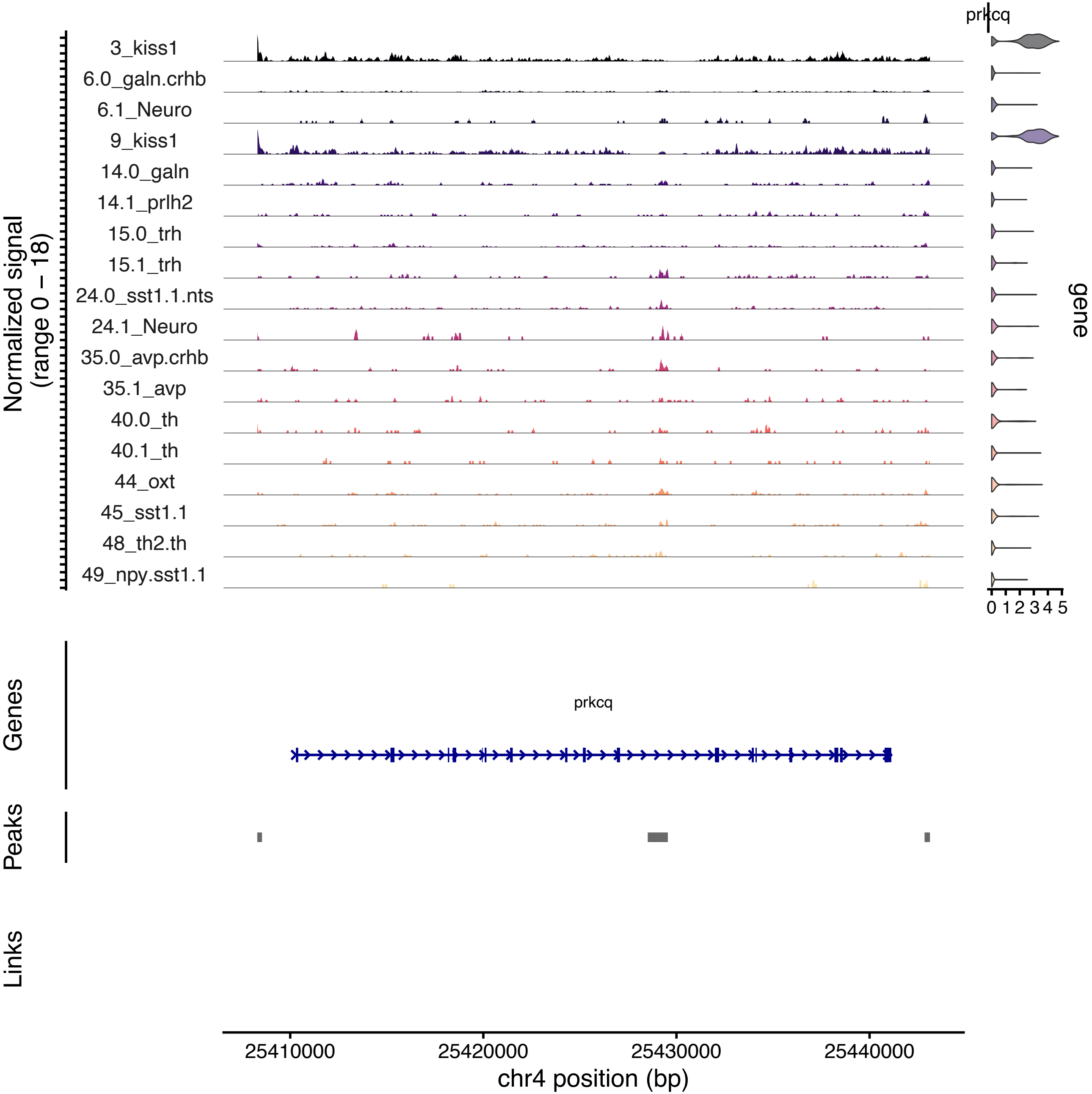

prkcq
Normalized signal
(range 0 – 18)
3_kiss1
6.0_galn.crhb
6.1_Neuro
9_kiss1
14.0_galn
14.1_prlh2
15.0_trh
15.1_trh
24.0_sst1.1.nts
24.1_Neuro
35.0_avp.crhb
35.1_avp
40.0_th
40.1_th
44_oxt
45_sst1.1
48_th2.th
49_npy.sst1.1
gene
0 1 2 3 4 5
Genes
prkcq
Peaks
Links
25410000 25420000 25430000 25440000
chr4 position (bp)

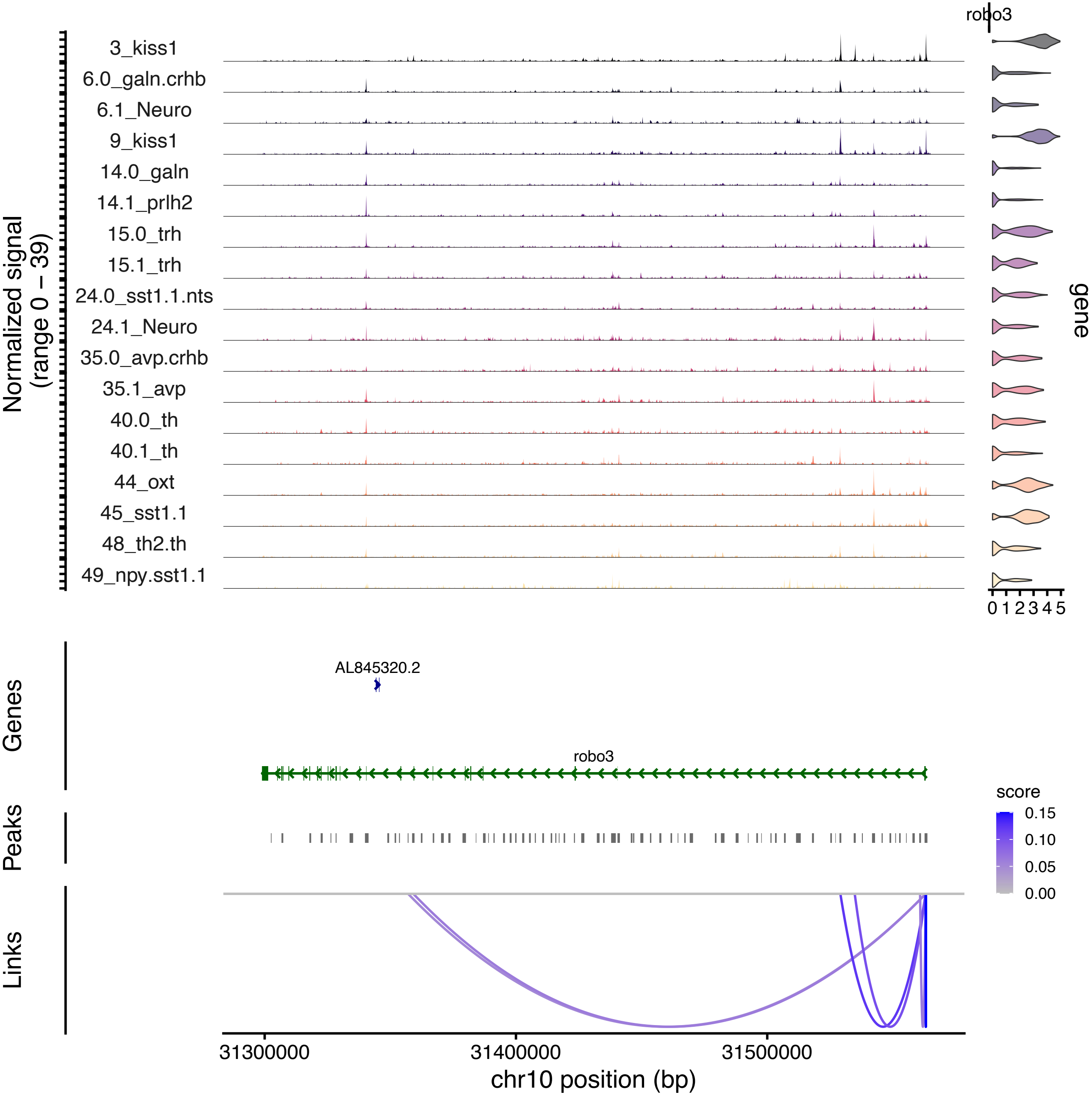

robo3
Normalized signal
(range 0 – 39)
3_kiss1
6.0_galn.crhb
6.1_Neuro
9_kiss1
14.0_galn
14.1_prlh2
15.0_trh
15.1_trh
24.0_sst1.1.nts
24.1_Neuro
35.0_avp.crhb
35.1_avp
40.0_th
40.1_th
44_oxt
45_sst1.1
48_th2.th
49_npy.sst1.1
gene
0 1 2 3 4 5
Genes
AL845320.2
robo3
Peaks
score
0.15
0.10
0.05
0.00
Links
31300000
31400000
31500000
chr10 position (bp)

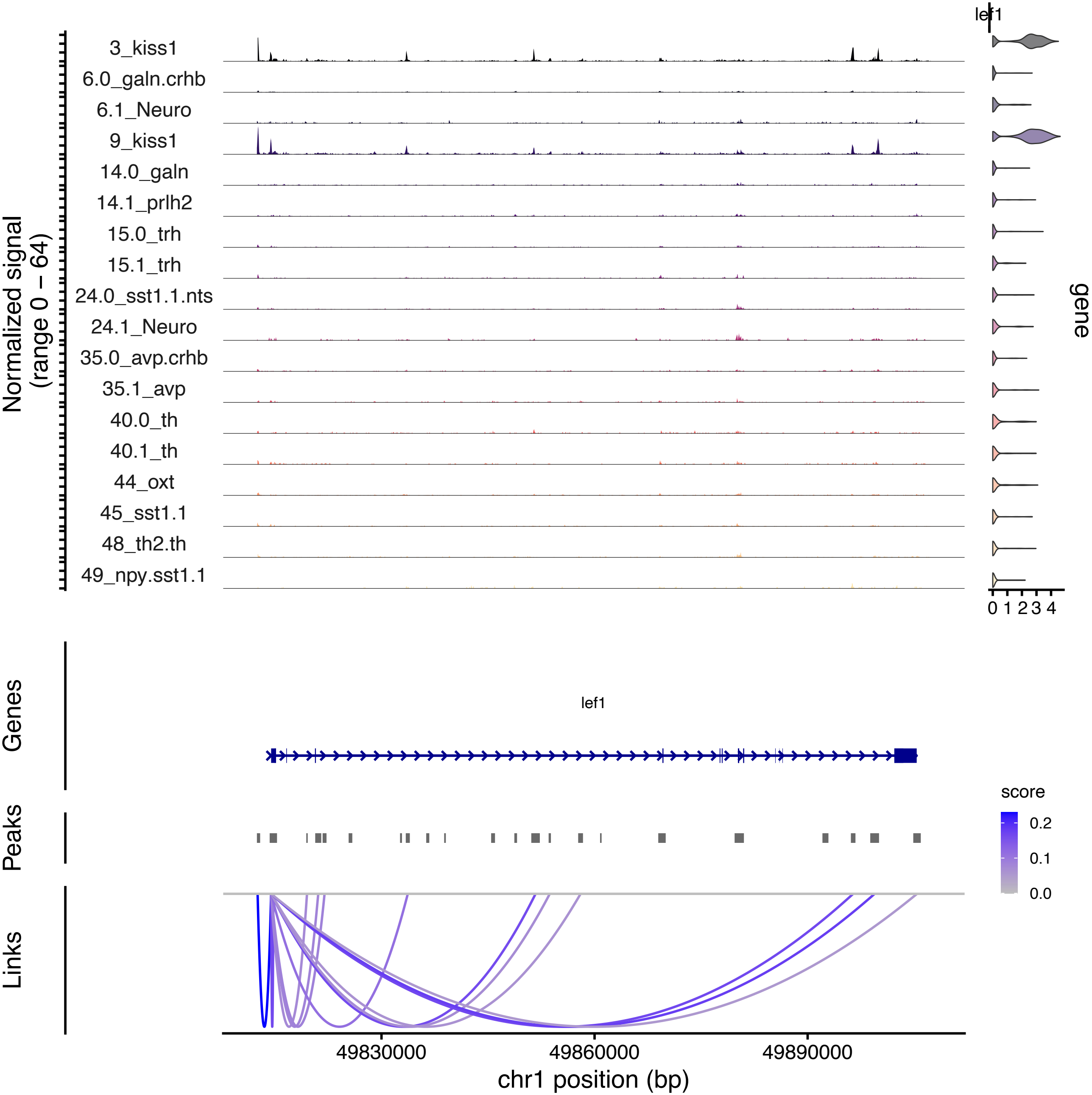

Normalized signal
(range 0 – 64)
3_kiss1
6.0_galn.crhb
6.1_Neuro
9_kiss1
14.0_galn
14.1_prlh2
15.0_trh
15.1_trh
24.0_sst1.1.nts
24.1_Neuro
35.0_avp.crhb
35.1_avp
40.0_th
40.1_th
44_oxt
45_sst1.1
48_th2.th
49_npy.sst1.1
lef1
gene
0 1 2 3 4
Genes
lef1
Peaks
Links
score
0.2
0.1
0.0
49830000
49860000
49890000
chr1 position (bp)

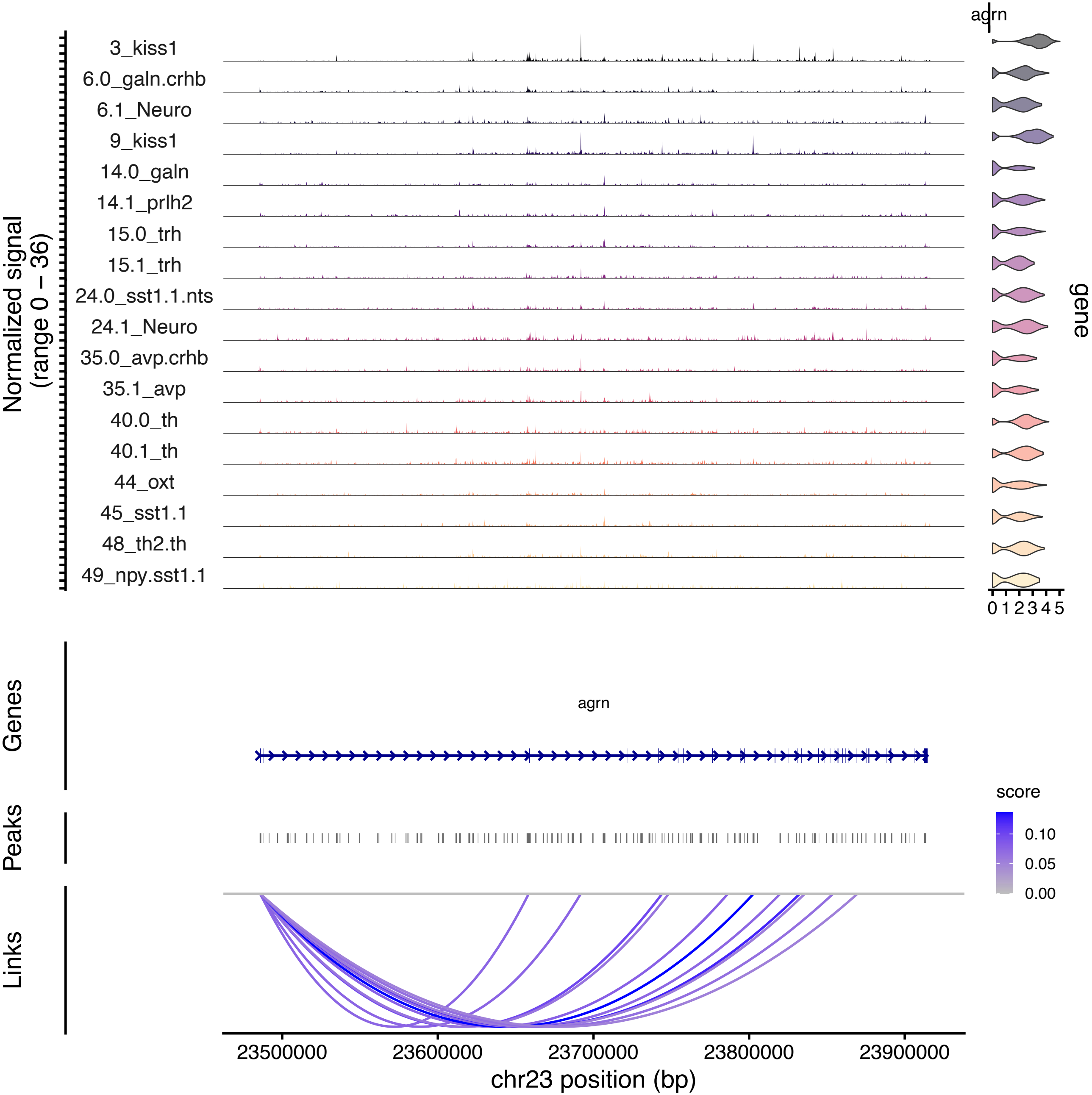

Normalized signal
(range 0 – 36)
3_kiss1
6.0_galn.crhb
6.1_Neuro
9_kiss1
14.0_galn
14.1_prlh2
15.0_trh
15.1_trh
24.0_sst1.1.nts
24.1_Neuro
35.0_avp.crhb
35.1_avp
40.0_th
40.1_th
44_oxt
45_sst1.1
48_th2.th
49_npy.sst1.1
agrn
gene
0 1 2 3 4 5
Genes
agrn
Peaks
Links
score
0.10
0.05
0.00
23500000 23600000 23700000 23800000 23900000
chr23 position (bp)

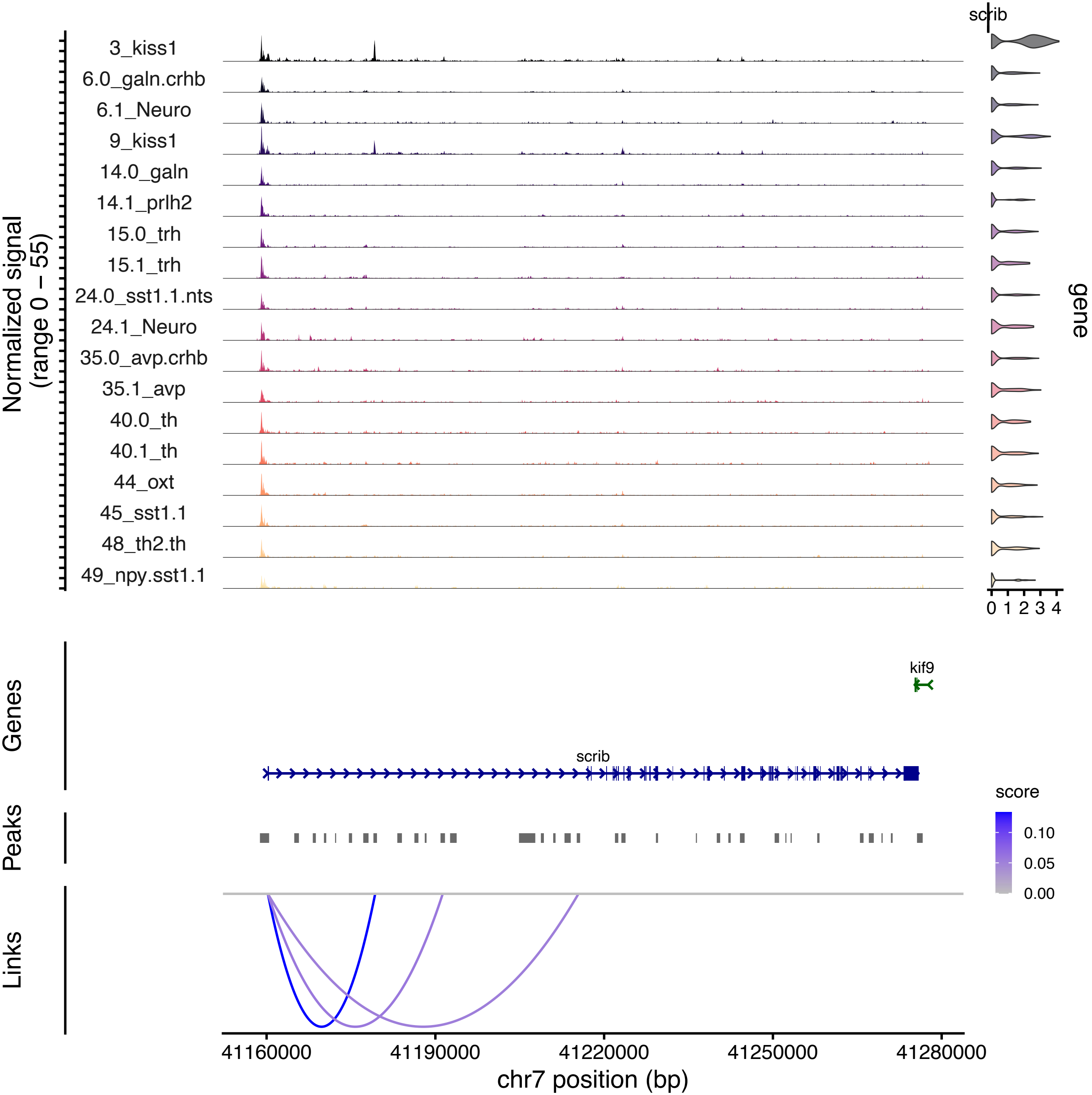

Normalized signal
(range 0 – 55)
3_kiss1
6.0_galn.crhb
6.1_Neuro
9_kiss1
14.0_galn
14.1_prlh2
15.0_trh
15.1_trh
24.0_sst1.1.nts
24.1_Neuro
35.0_avp.crhb
35.1_avp
40.0_th
40.1_th
44_oxt
45_sst1.1
48_th2.th
49_npy.sst1.1
scrib
gene
0 1 2 3 4
Genes
kif9
scrib
Peaks
score
0.10
0.05
0.00
Links
41160000
41190000
41220000
41250000
41280000
chr7 position (bp)

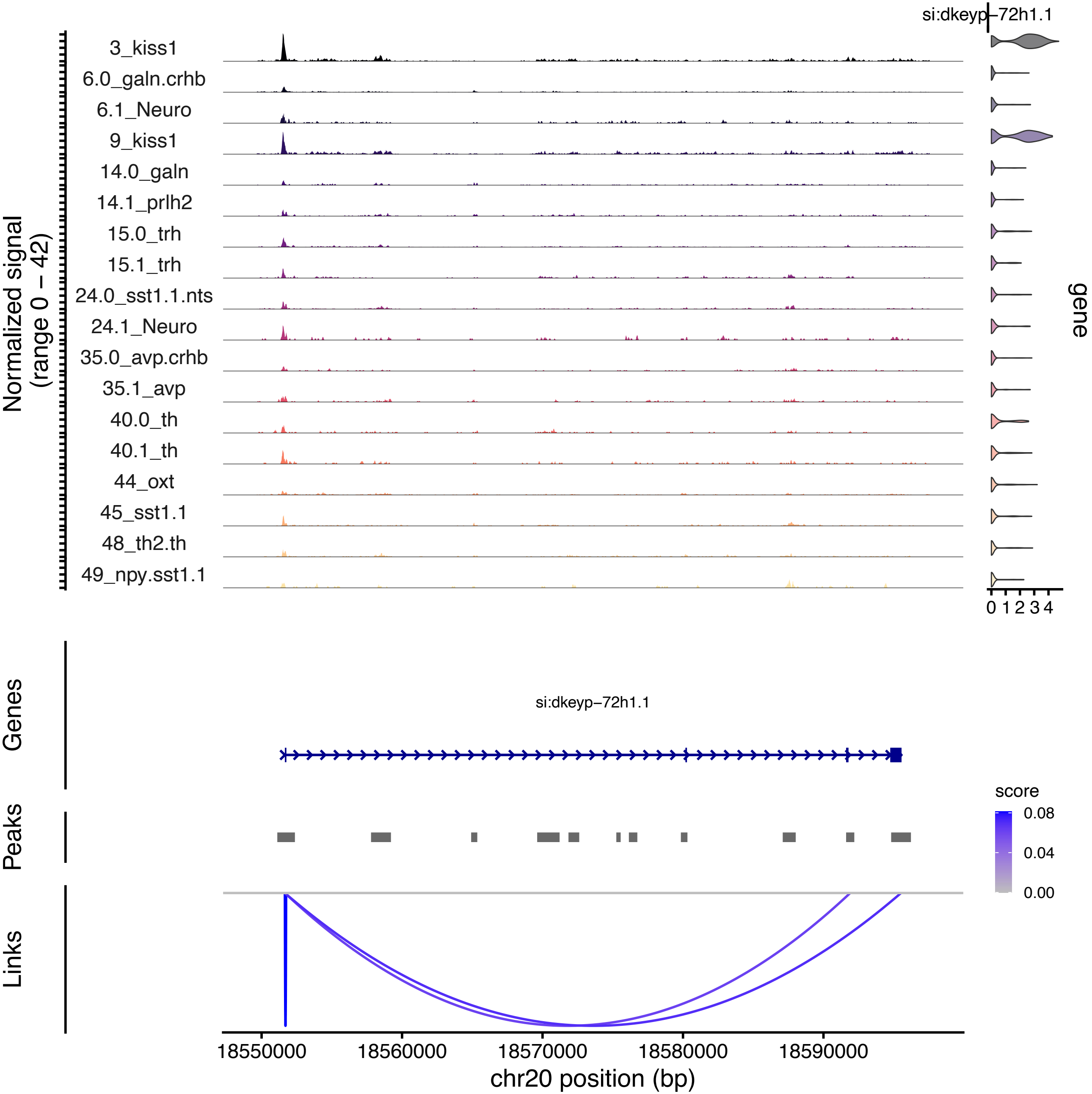

si:dkeyp−72h1.1
Normalized signal
(range 0 − 42)
3_kiss1
6.0_galn.crhb
6.1_Neuro
9_kiss1
14.0_galn
14.1_prlh2
15.0_trh
15.1_trh
24.0_sst1.1.nts
24.1_Neuro
35.0_avp.crhb
35.1_avp
40.0_th
40.1_th
44_oxt
45_sst1.1
48_th2.th
49_npy.sst1.1
gene
0 1 2 3 4
Genes
si:dkeyp−72h1.1
Peaks
score
0.08
0.04
0.00
Links
18550000
18560000
18570000
18580000
18590000
chr20 position (bp)

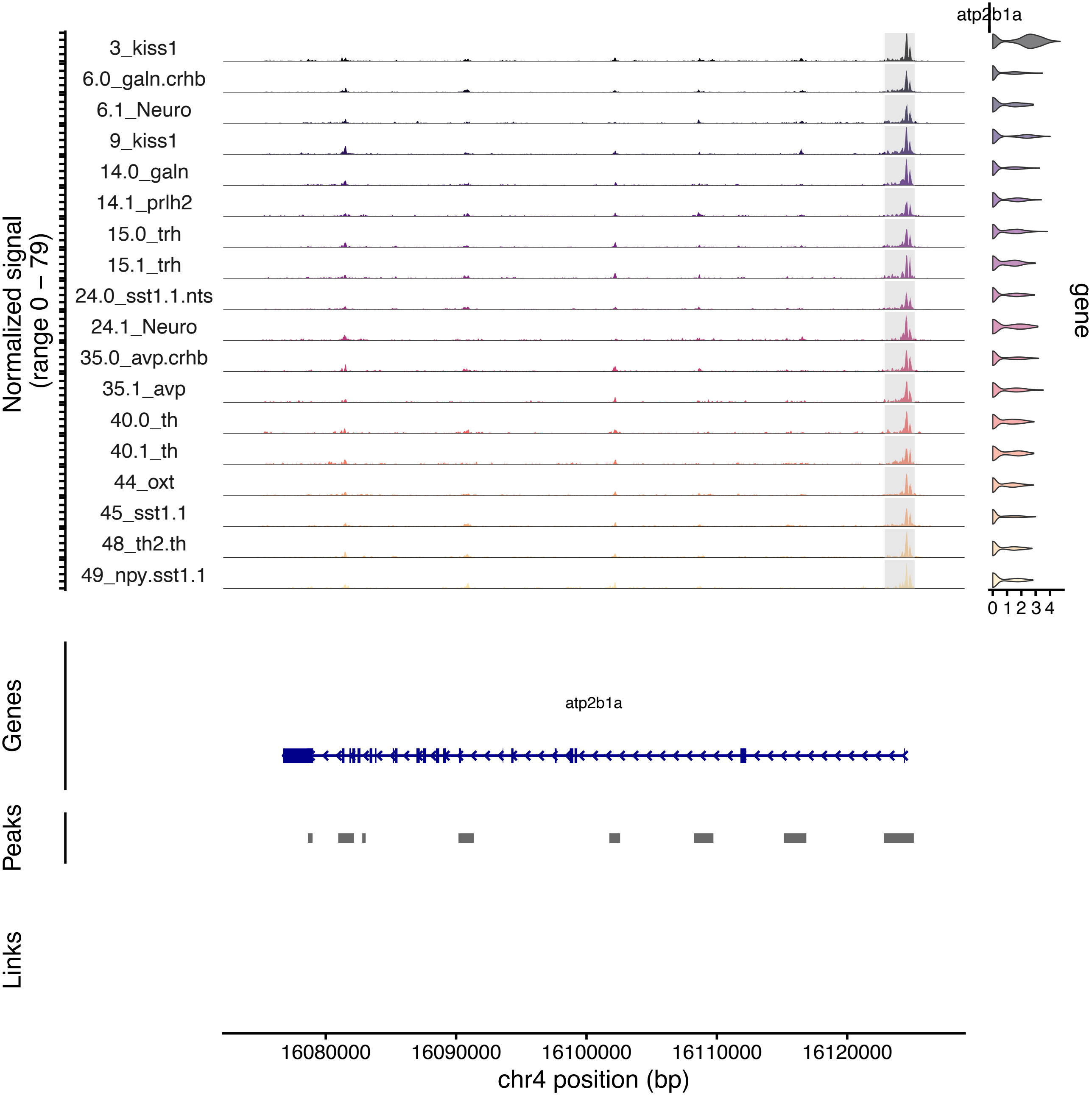

atp2b1a
Normalized signal
(range 0 – 79)
3_kiss1
6.0_galn.crhb
6.1_Neuro
9_kiss1
14.0_galn
14.1_prlh2
15.0_trh
15.1_trh
24.0_sst1.1.nts
24.1_Neuro
35.0_avp.crhb
35.1_avp
40.0_th
40.1_th
44_oxt
45_sst1.1
48_th2.th
49_npy.sst1.1
gene
0 1 2 3 4
Genes
atp2b1a
Peaks
Links
16080000 16090000 16100000 16110000 16120000
chr4 position (bp)

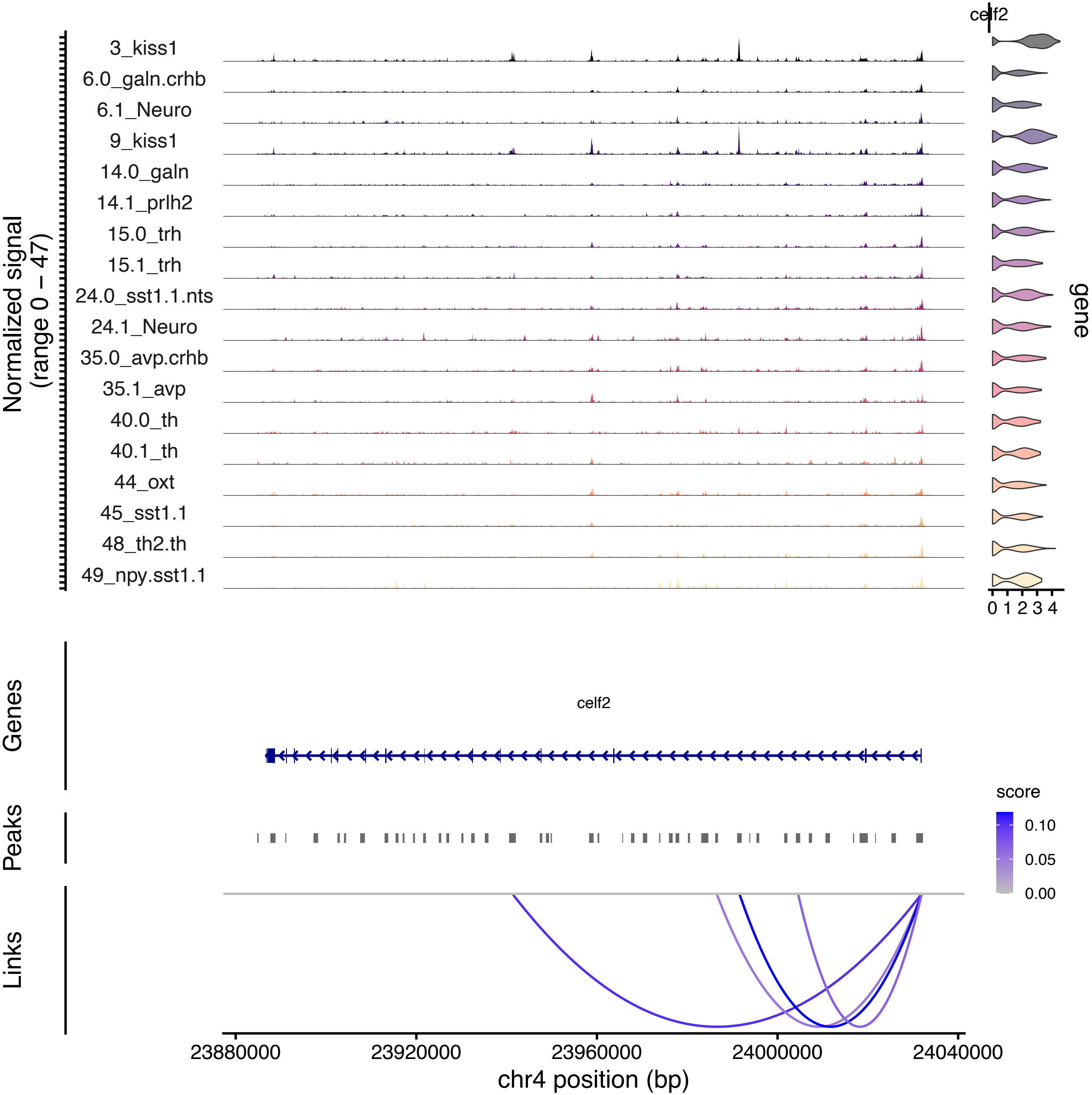

Normalized signal
(range 0 – 47)
3_kiss1
6.0_galn.crhb
6.1_Neuro
9_kiss1
14.0_galn
14.1_prlh2
15.0_trh
15.1_trh
24.0_sst1.1.nts
24.1_Neuro
35.0_avp.crhb
35.1_avp
40.0_th
40.1_th
44_oxt
45_sst1.1
48_th2.th
49_npy.sst1.1
celf2
gene
0 1 2 3 4
Genes
celf2
Peaks
Links
score
0.10
0.05
0.00
23880000
23920000
23960000
24000000
24040000
chr4 position (bp)

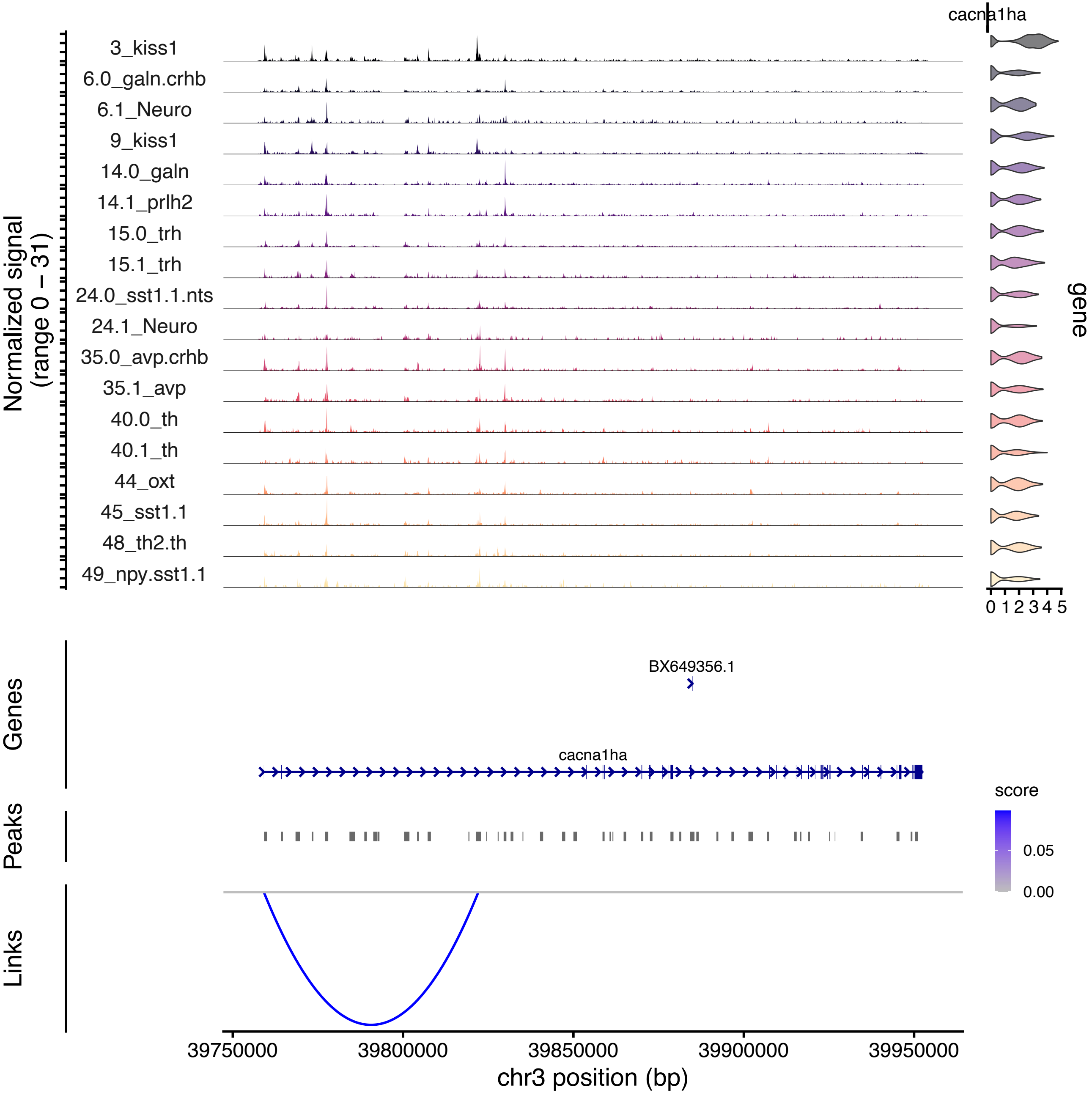

cacna1ha
Normalized signal
(range 0 – 31)
3_kiss1
6.0_galn.crhb
6.1_Neuro
9_kiss1
14.0_galn
14.1_prlh2
15.0_trh
15.1_trh
24.0_sst1.1.nts
24.1_Neuro
35.0_avp.crhb
35.1_avp
40.0_th
40.1_th
44_oxt
45_sst1.1
48_th2.th
49_npy.sst1.1
gene
0 1 2 3 4 5
Genes
BX649356.1
cacna1ha
Peaks
Links
score
0.05
0.00
39750000
39800000
39850000
39900000
39950000
chr3 position (bp)

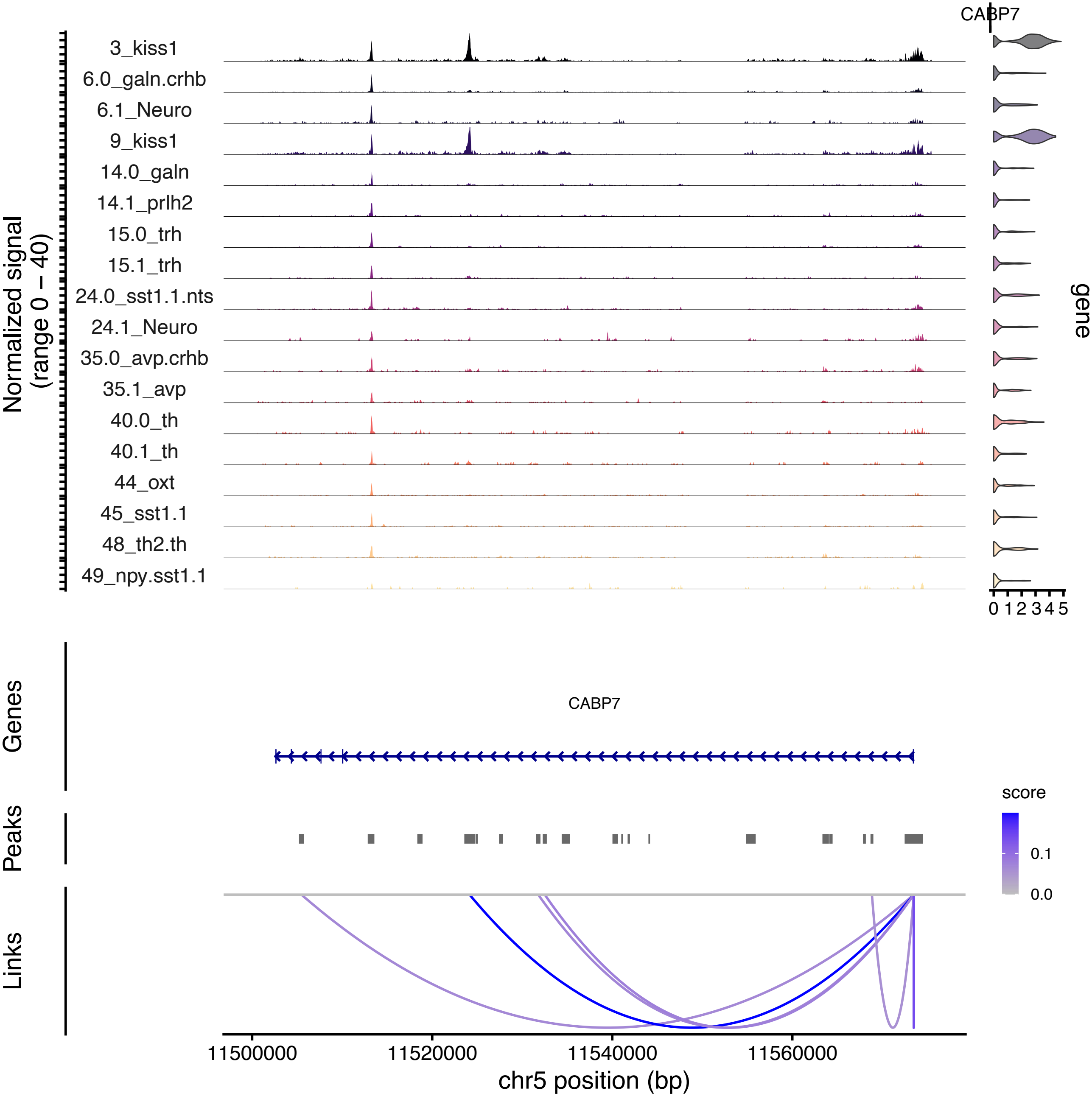

Normalized signal
(range 0 – 40)
3_kiss1
6.0_galn.crhb
6.1_Neuro
9_kiss1
14.0_galn
14.1_prlh2
15.0_trh
15.1_trh
24.0_sst1.1.nts
24.1_Neuro
35.0_avp.crhb
35.1_avp
40.0_th
40.1_th
44_oxt
45_sst1.1
48_th2.th
49_npy.sst1.1
CABP7
gene
0 1 2 3 4 5
Genes
CABP7
Peaks
Links
score
0.1
0.0
11500000
11520000
11540000
11560000
chr5 position (bp)

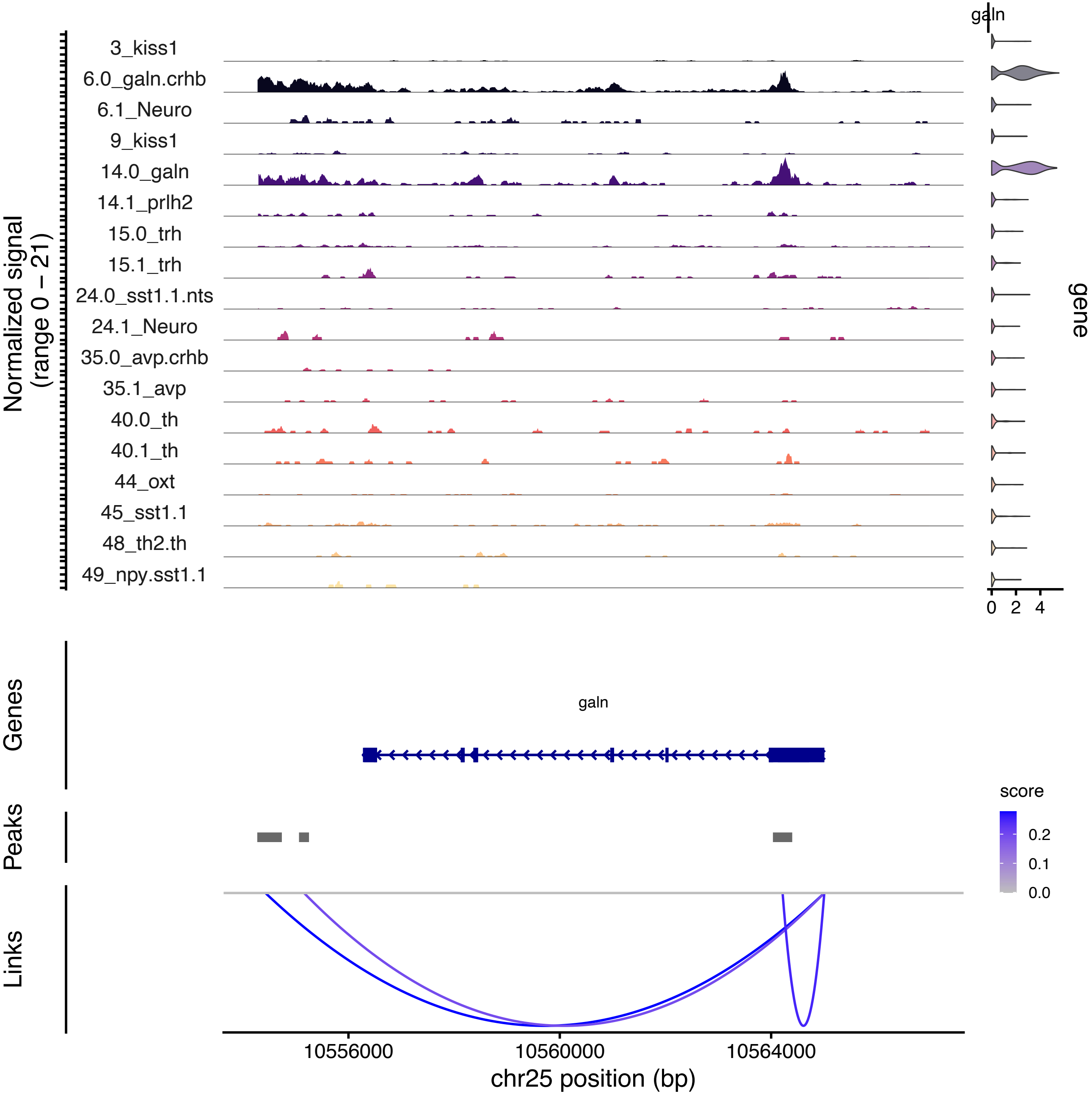

Normalized signal
(range 0 – 21)
3_kiss1
6.0_galn.crhb
6.1_Neuro
9_kiss1
14.0_galn
14.1_prlh2
15.0_trh
15.1_trh
24.0_sst1.1.nts
24.1_Neuro
35.0_avp.crhb
35.1_avp
40.0_th
40.1_th
44_oxt
45_sst1.1
48_th2.th
49_npy.sst1.1
galn
gene
0 2 4
Genes
galn
Peaks
score
0.2
0.1
0.0
Links
10556000 10560000 10564000
chr25 position (bp)

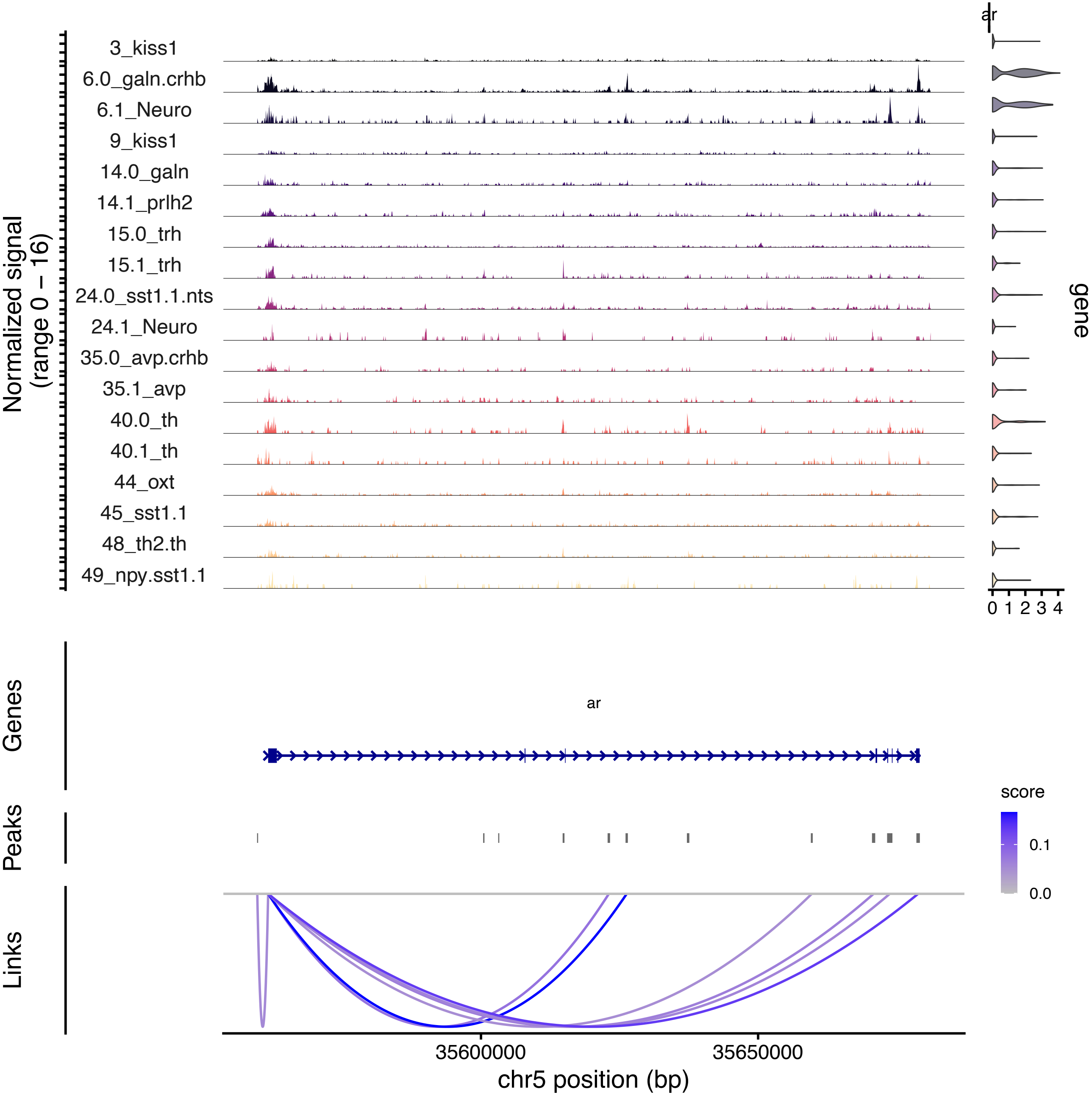

Normalized signal
(range 0 – 16)
3_kiss1
6.0_galn.crhb
6.1_Neuro
9_kiss1
14.0_galn
14.1_prlh2
15.0_trh
15.1_trh
24.0_sst1.1.nts
24.1_Neuro
35.0_avp.crhb
35.1_avp
40.0_th
40.1_th
44_oxt
45_sst1.1
48_th2.th
49_npy.sst1.1
ar
gene
0 1 2 3 4
Genes
ar
Peaks
Links
score
0.1
0.0
35600000
35650000
chr5 position (bp)

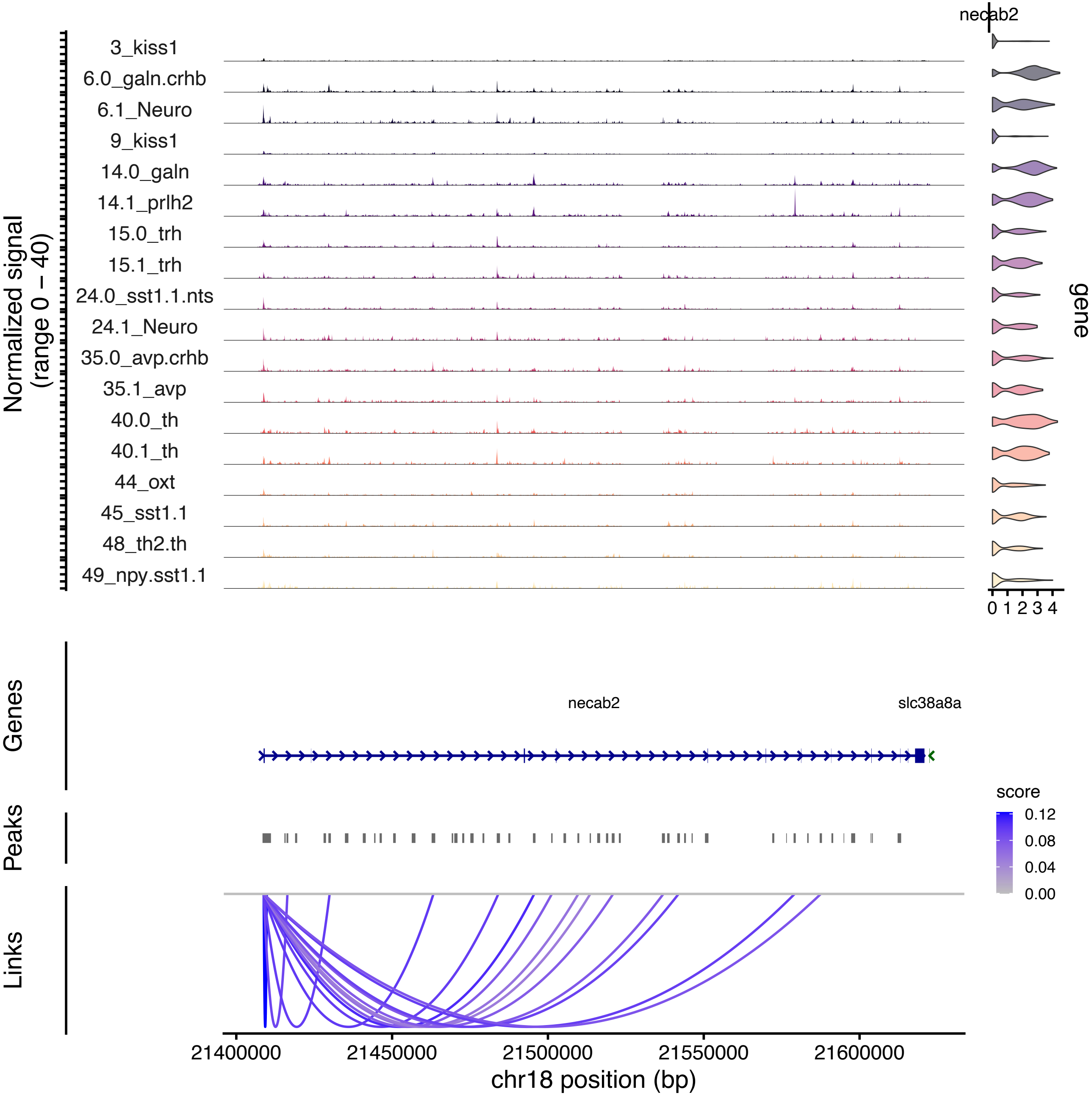

necab2
Normalized signal
(range 0 – 40)
3_kiss1
6.0_galn.crhb
6.1_Neuro
9_kiss1
14.0_galn
14.1_prlh2
15.0_trh
15.1_trh
24.0_sst1.1.nts
24.1_Neuro
35.0_avp.crhb
35.1_avp
40.0_th
40.1_th
44_oxt
45_sst1.1
48_th2.th
49_npy.sst1.1
gene
0 1 2 3 4
Genes
necab2
slc38a8a
Peaks
score
0.12
0.08
0.04
0.00
Links
21400000
21450000
21500000
21550000
21600000
chr18 position (bp)

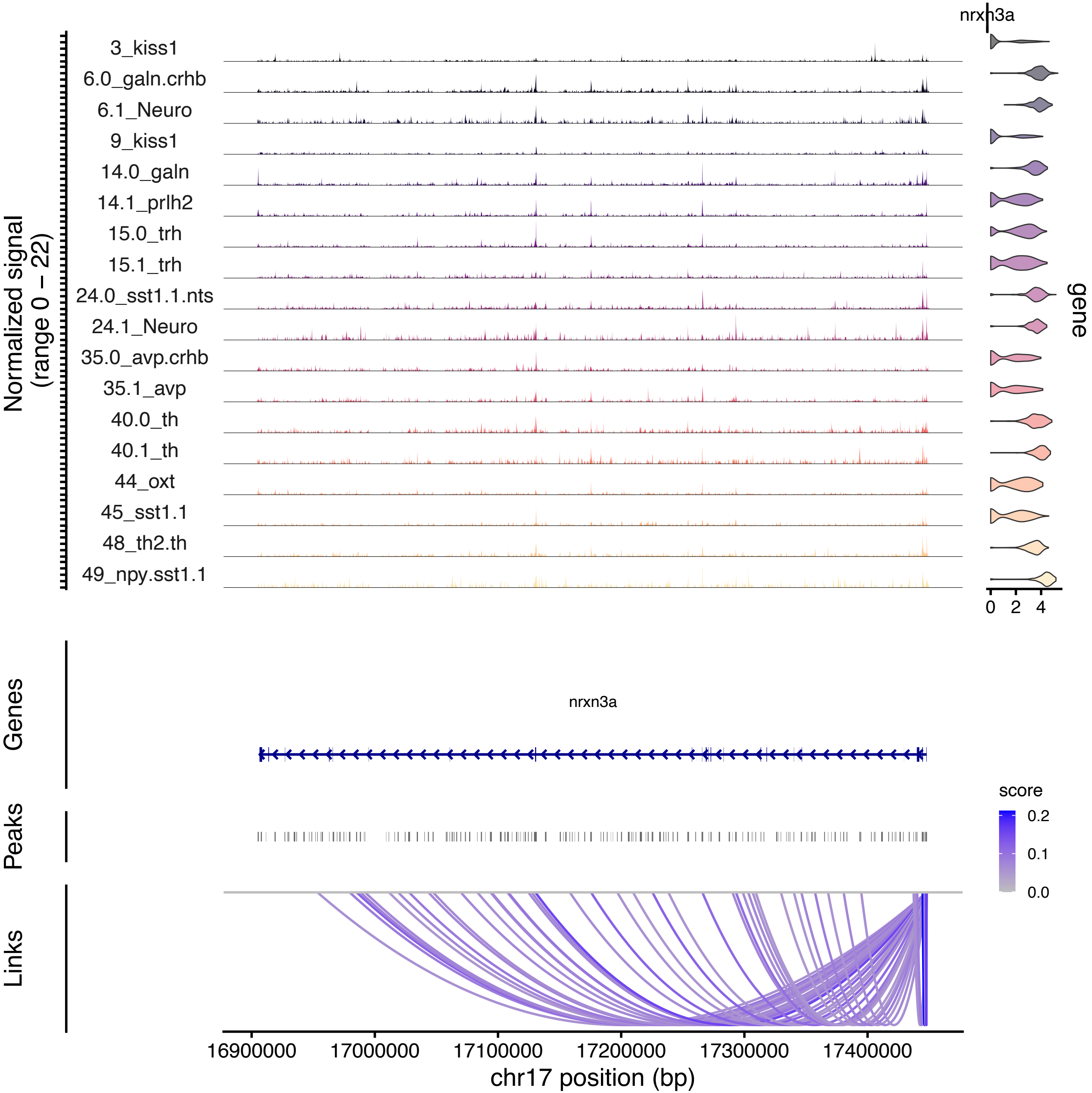

nrxn3a
Normalized signal
(range 0 – 22)
3_kiss1
6.0_galn.crhb
6.1_Neuro
9_kiss1
14.0_galn
14.1_prlh2
15.0_trh
15.1_trh
24.0_sst1.1.nts
24.1_Neuro
35.0_avp.crhb
35.1_avp
40.0_th
40.1_th
44_oxt
45_sst1.1
48_th2.th
49_npy.sst1.1
gene
0 2 4
Genes
nrxn3a
Peaks
score
0.2
0.1
0.0
Links
16900000 17000000 17100000 17200000 17300000 17400000
chr17 position (bp)

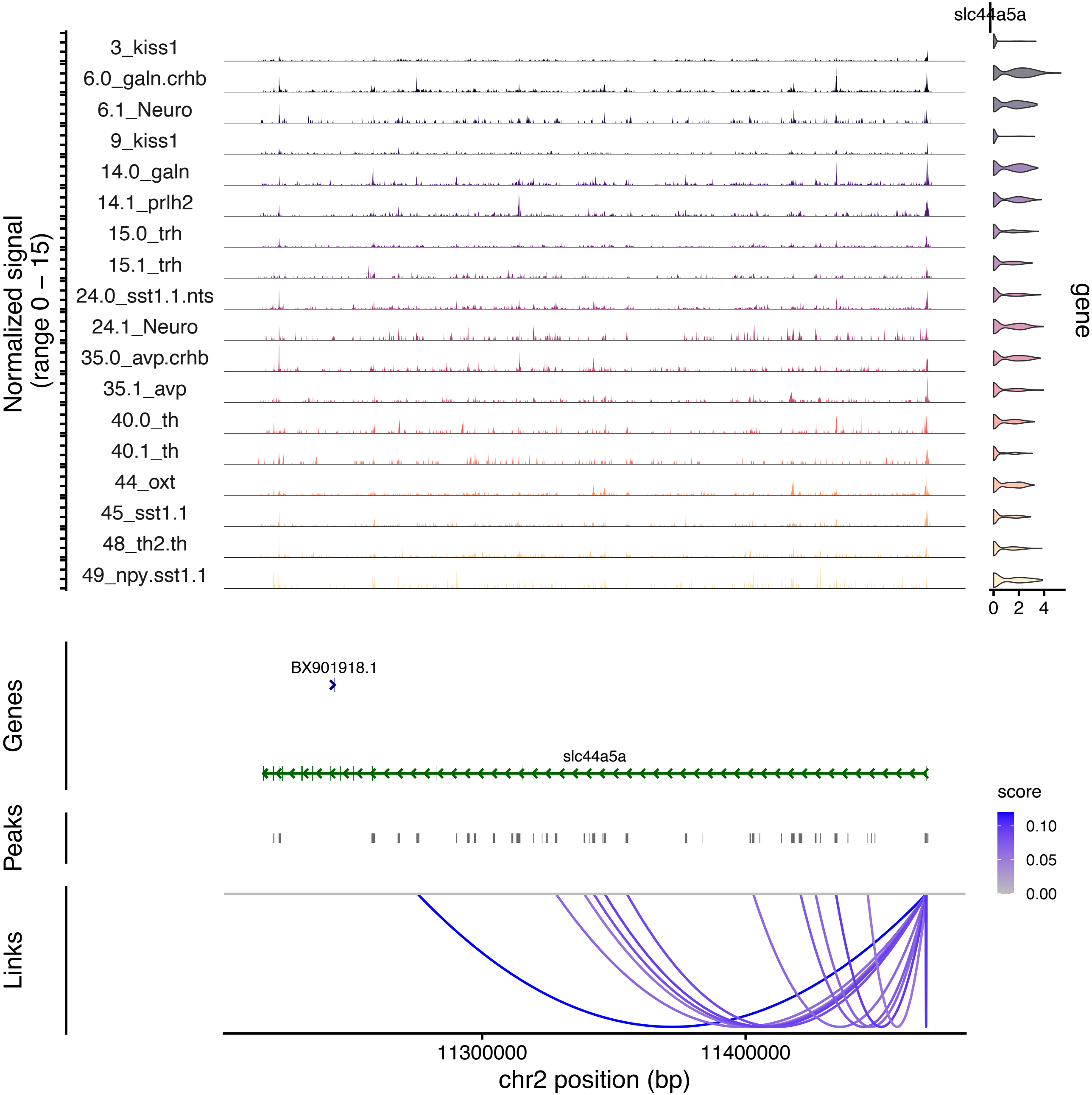

slc44a5a
Normalized signal
(range 0 – 15)
3_kiss1
6.0_galn.crhb
6.1_Neuro
9_kiss1
14.0_galn
14.1_prlh2
15.0_trh
15.1_trh
24.0_sst1.1.nts
24.1_Neuro
35.0_avp.crhb
35.1_avp
40.0_th
40.1_th
44_oxt
45_sst1.1
48_th2.th
49_npy.sst1.1
gene
0 2 4
Genes
BX901918.1
slc44a5a
Peaks
score
0.10
0.05
0.00
Links
11300000
11400000
chr2 position (bp)

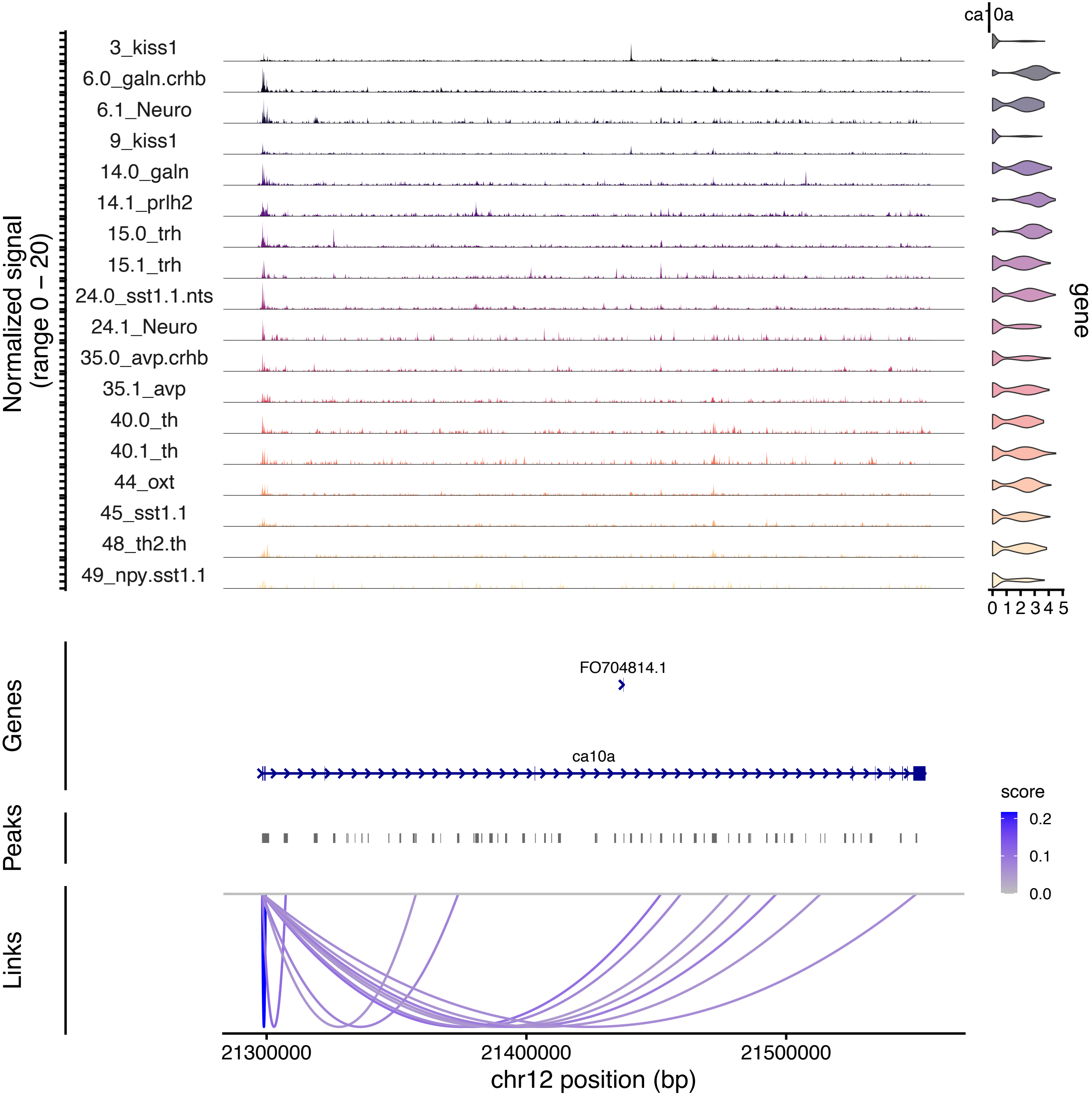

Normalized signal
(range 0 – 20)
3_kiss1
6.0_galn.crhb
6.1_Neuro
9_kiss1
14.0_galn
14.1_prlh2
15.0_trh
15.1_trh
24.0_sst1.1.nts
24.1_Neuro
35.0_avp.crhb
35.1_avp
40.0_th
40.1_th
44_oxt
45_sst1.1
48_th2.th
49_npy.sst1.1
ca10a
gene
0 1 2 3 4 5
Genes
FO704814.1
ca10a
Peaks
Links
score
0.2
0.1
0.0
21300000
21400000
21500000
chr12 position (bp)

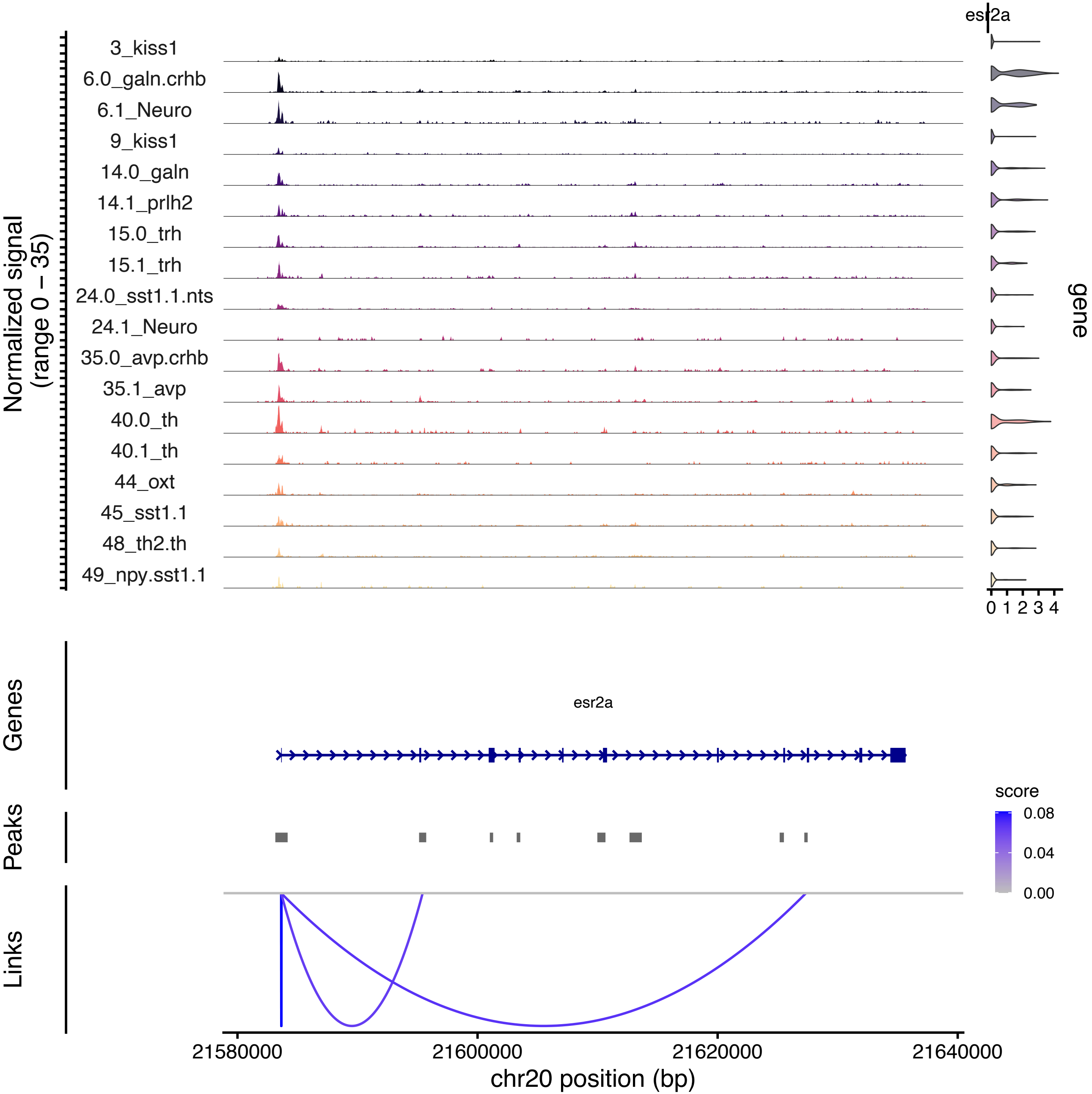

esr2a
Normalized signal
(range 0 – 35)
3_kiss1
6.0_galn.crhb
6.1_Neuro
9_kiss1
14.0_galn
14.1_prlh2
15.0_trh
15.1_trh
24.0_sst1.1.nts
24.1_Neuro
35.0_avp.crhb
35.1_avp
40.0_th
40.1_th
44_oxt
45_sst1.1
48_th2.th
49_npy.sst1.1
gene
0 1 2 3 4
Genes
esr2a
Peaks
score
0.08
0.04
0.00
Links
21580000
21600000
21620000
21640000
chr20 position (bp)

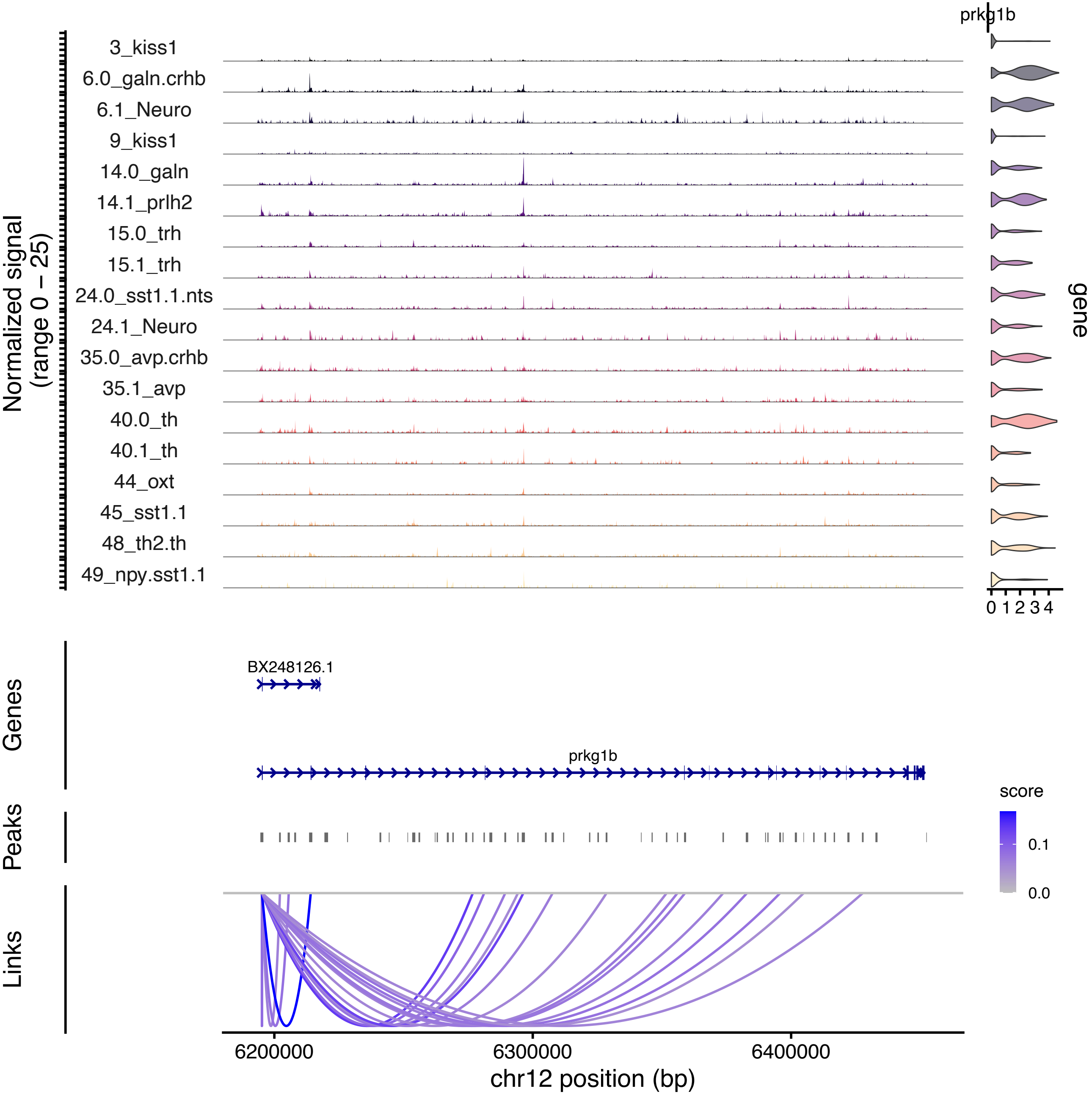

prkg1b
Normalized signal
(range 0 – 25)
3_kiss1
6.0_galn.crhb
6.1_Neuro
9_kiss1
14.0_galn
14.1_prlh2
15.0_trh
15.1_trh
24.0_sst1.1.nts
24.1_Neuro
35.0_avp.crhb
35.1_avp
40.0_th
40.1_th
44_oxt
45_sst1.1
48_th2.th
49_npy.sst1.1
gene
0 1 2 3 4
Genes
BX248126.1
prkg1b
Peaks
Links
score
0.1
0.0
6200000
6300000
6400000
chr12 position (bp)

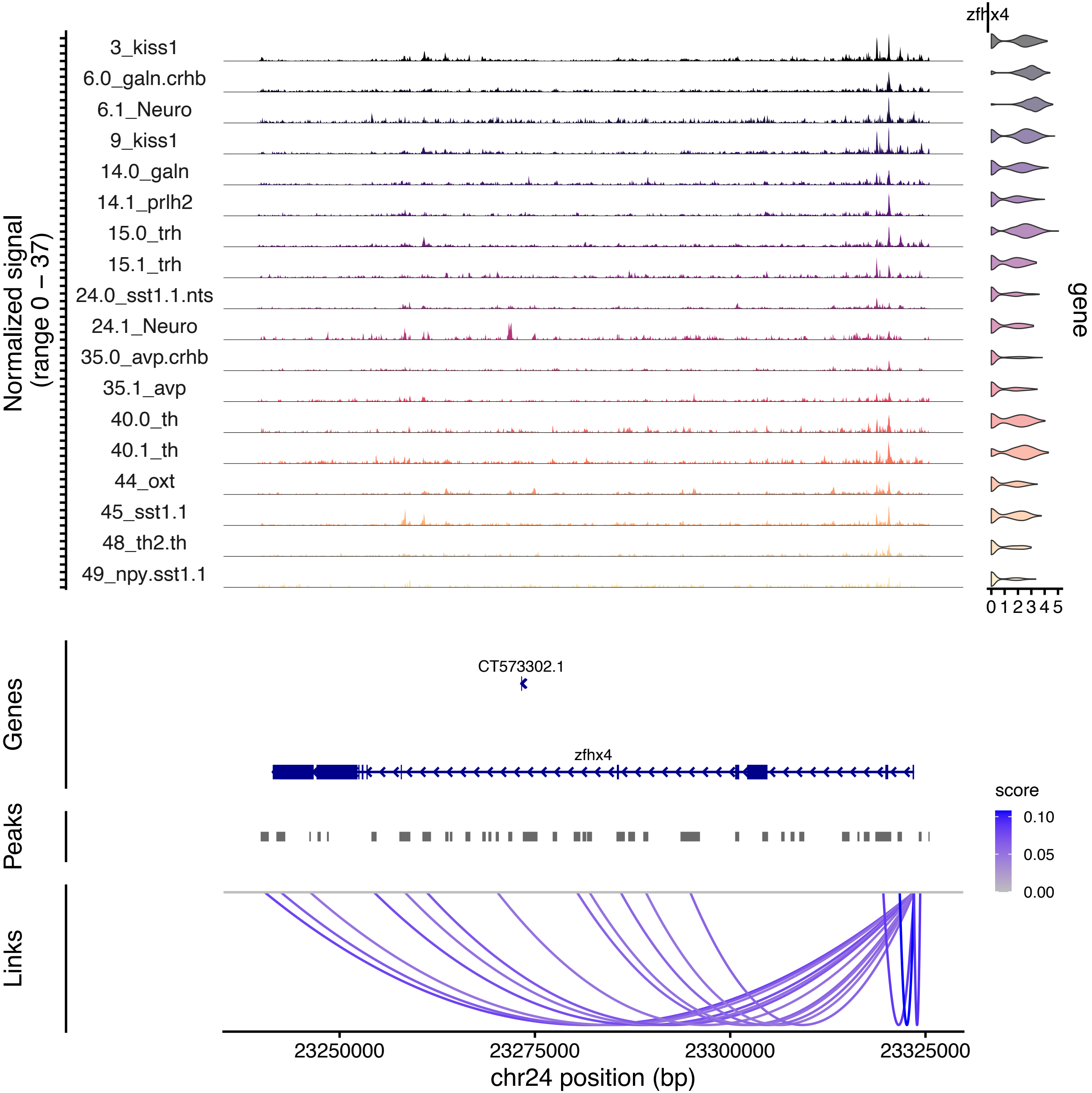

zfhx4
Normalized signal
(range 0 – 37)
3_kiss1
6.0_galn.crhb
6.1_Neuro
9_kiss1
14.0_galn
14.1_prlh2
15.0_trh
15.1_trh
24.0_sst1.1.nts
24.1_Neuro
35.0_avp.crhb
35.1_avp
40.0_th
40.1_th
44_oxt
45_sst1.1
48_th2.th
49_npy.sst1.1
gene
0 1 2 3 4 5
Genes
CT573302.1
zfhx4
Peaks
score
0.10
0.05
0.00
Links
23250000
23275000
23300000
23325000
chr24 position (bp)

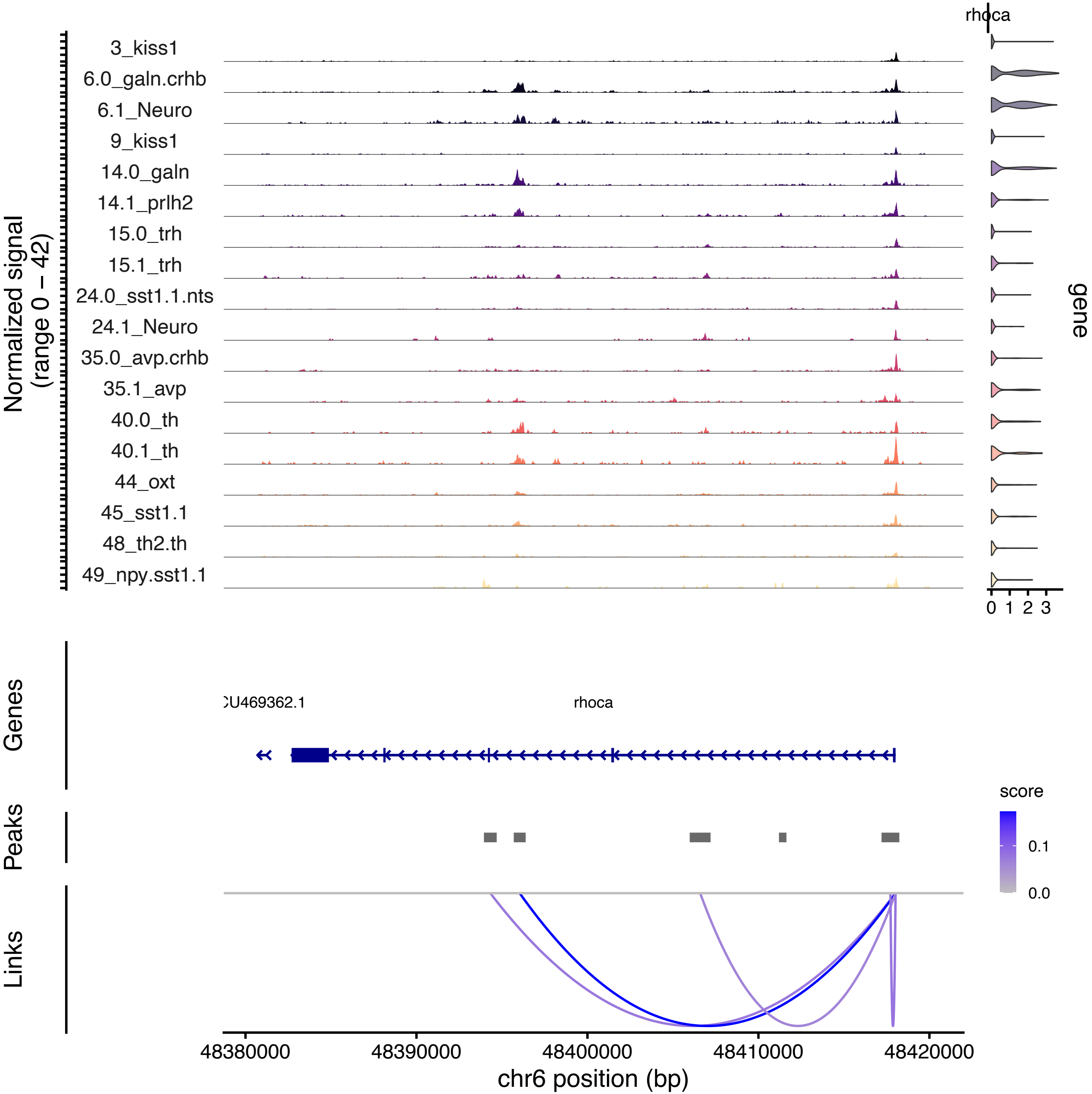

rhoca
Normalized signal
(range 0 – 42)
3_kiss1
6.0_galn.crhb
6.1_Neuro
9_kiss1
14.0_galn
14.1_prlh2
15.0_trh
15.1_trh
24.0_sst1.1.nts
24.1_Neuro
35.0_avp.crhb
35.1_avp
40.0_th
40.1_th
44_oxt
45_sst1.1
48_th2.th
49_npy.sst1.1
gene
0 1 2 3
Genes
CU469362.1
rhoca
Peaks
Links
score
0.1
0.0
48380000
48390000
48400000
48410000
48420000
chr6 position (bp)

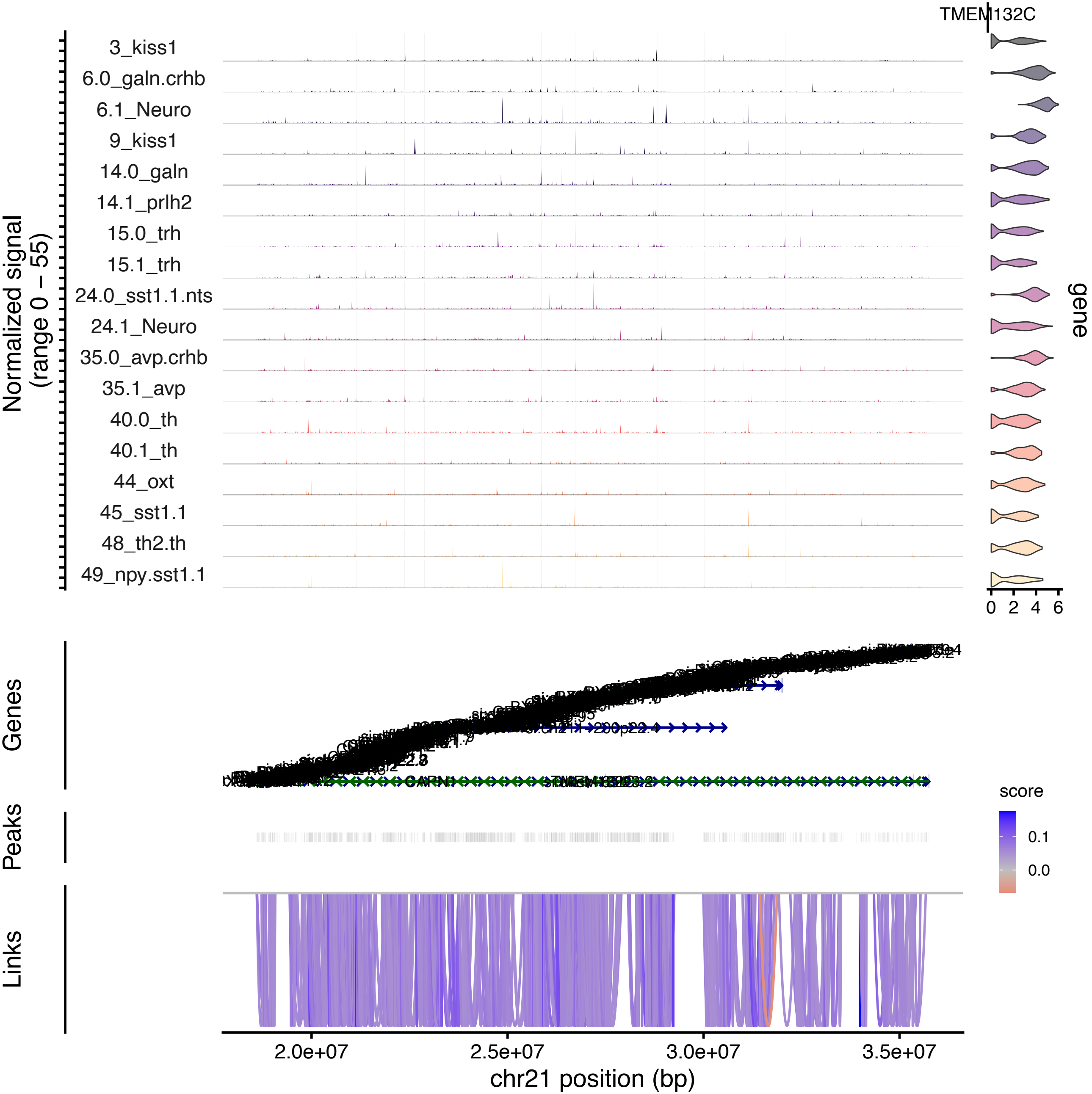

TMEM132C
Normalized signal
(range 0 – 55)
3_kiss1
6.0_galn.crhb
6.1_Neuro
9_kiss1
14.0_galn
14.1_prlh2
15.0_trh
15.1_trh
24.0_sst1.1.nts
24.1_Neuro
35.0_avp.crhb
35.1_avp
40.0_th
40.1_th
44_oxt
45_sst1.1
48_th2.th
49_npy.sst1.1
gene
0 2 4 6
Genes
CAPN1
TMEM132C
Peaks
score
0.1
0.0
Links
2.0e+07
2.5e+07
3.0e+07
3.5e+07
chr21 position (bp)

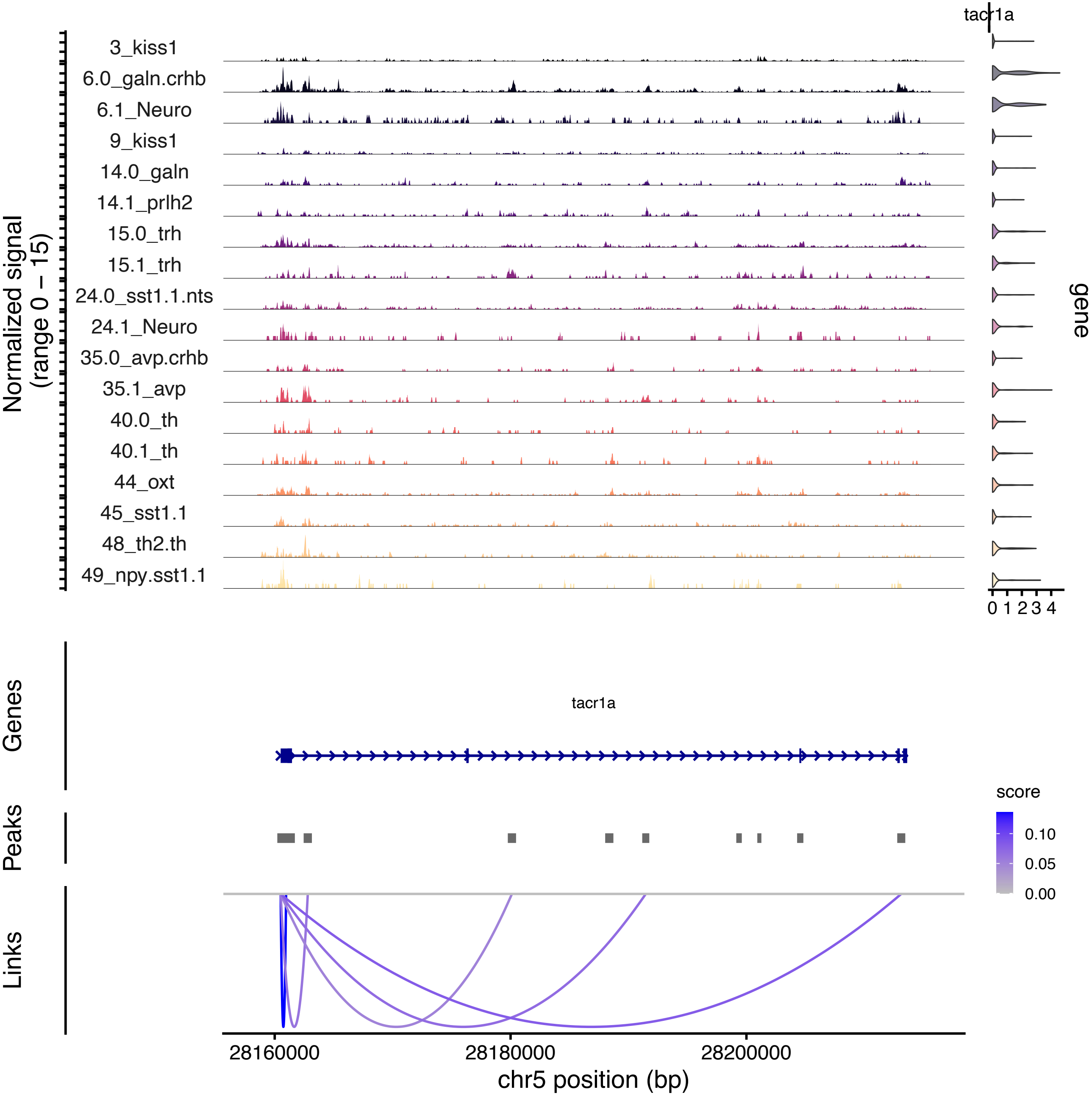

Normalized signal
(range 0 – 15)
3_kiss1
6.0_galn.crhb
6.1_Neuro
9_kiss1
14.0_galn
14.1_prlh2
15.0_trh
15.1_trh
24.0_sst1.1.nts
24.1_Neuro
35.0_avp.crhb
35.1_avp
40.0_th
40.1_th
44_oxt
45_sst1.1
48_th2.th
49_npy.sst1.1
tacr1a
gene
0 1 2 3 4
Genes
tacr1a
Peaks
Links
score
0.10
0.05
0.00
28160000
28180000
28200000
chr5 position (bp)

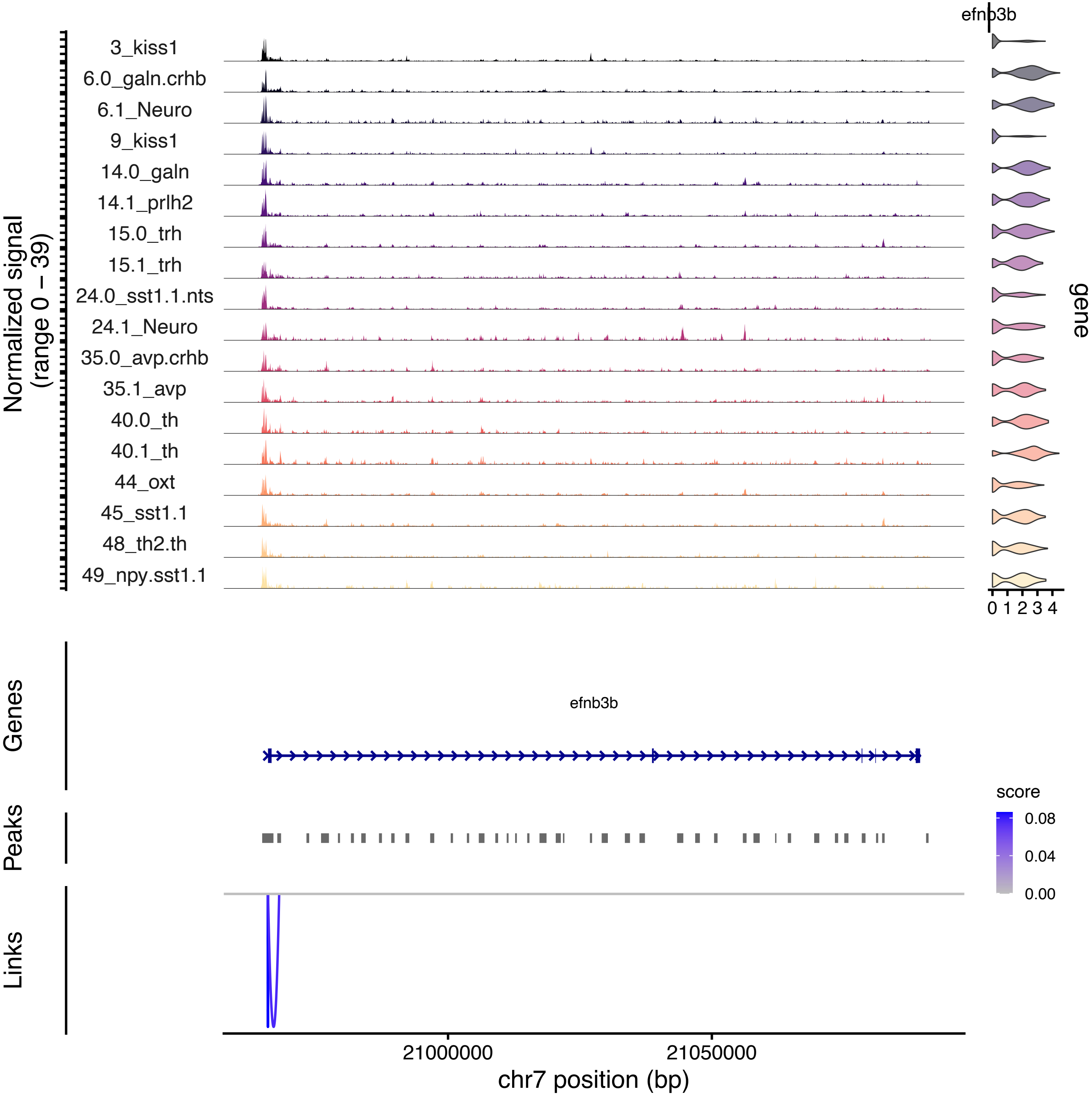

efnb3b
Normalized signal
(range 0 – 39)
3_kiss1
6.0_galn.crhb
6.1_Neuro
9_kiss1
14.0_galn
14.1_prlh2
15.0_trh
15.1_trh
24.0_sst1.1.nts
24.1_Neuro
35.0_avp.crhb
35.1_avp
40.0_th
40.1_th
44_oxt
45_sst1.1
48_th2.th
49_npy.sst1.1
gene
0 1 2 3 4
Genes
efnb3b
Peaks
score
0.08
0.04
0.00
Links
21000000
21050000
chr7 position (bp)

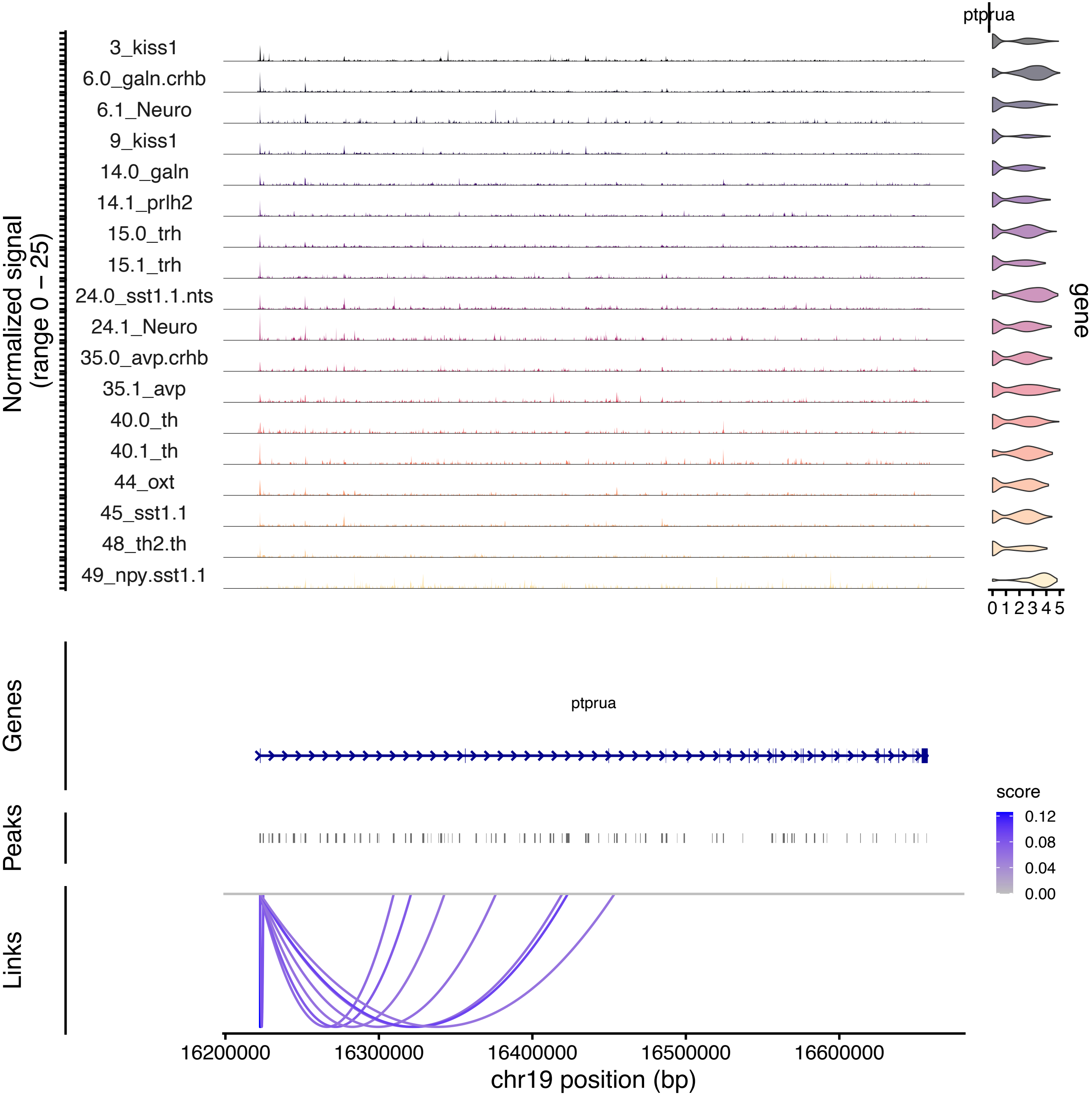


ptprua
Normalized signal
(range 0 – 25)
3_kiss1
6.0_galn.crhb
6.1_Neuro
9_kiss1
14.0_galn
14.1_prlh2
15.0_trh
15.1_trh
24.0_sst1.1.nts
24.1_Neuro
35.0_avp.crhb
35.1_avp
40.0_th
40.1_th
44_oxt
45_sst1.1
48_th2.th
49_npy.sst1.1
gene
0 1 2 3 4 5
Genes
ptprua
Peaks
Links
score
0.12
0.08
0.04
0.00
16200000
16300000
16400000
16500000
16600000
chr19 position (bp)

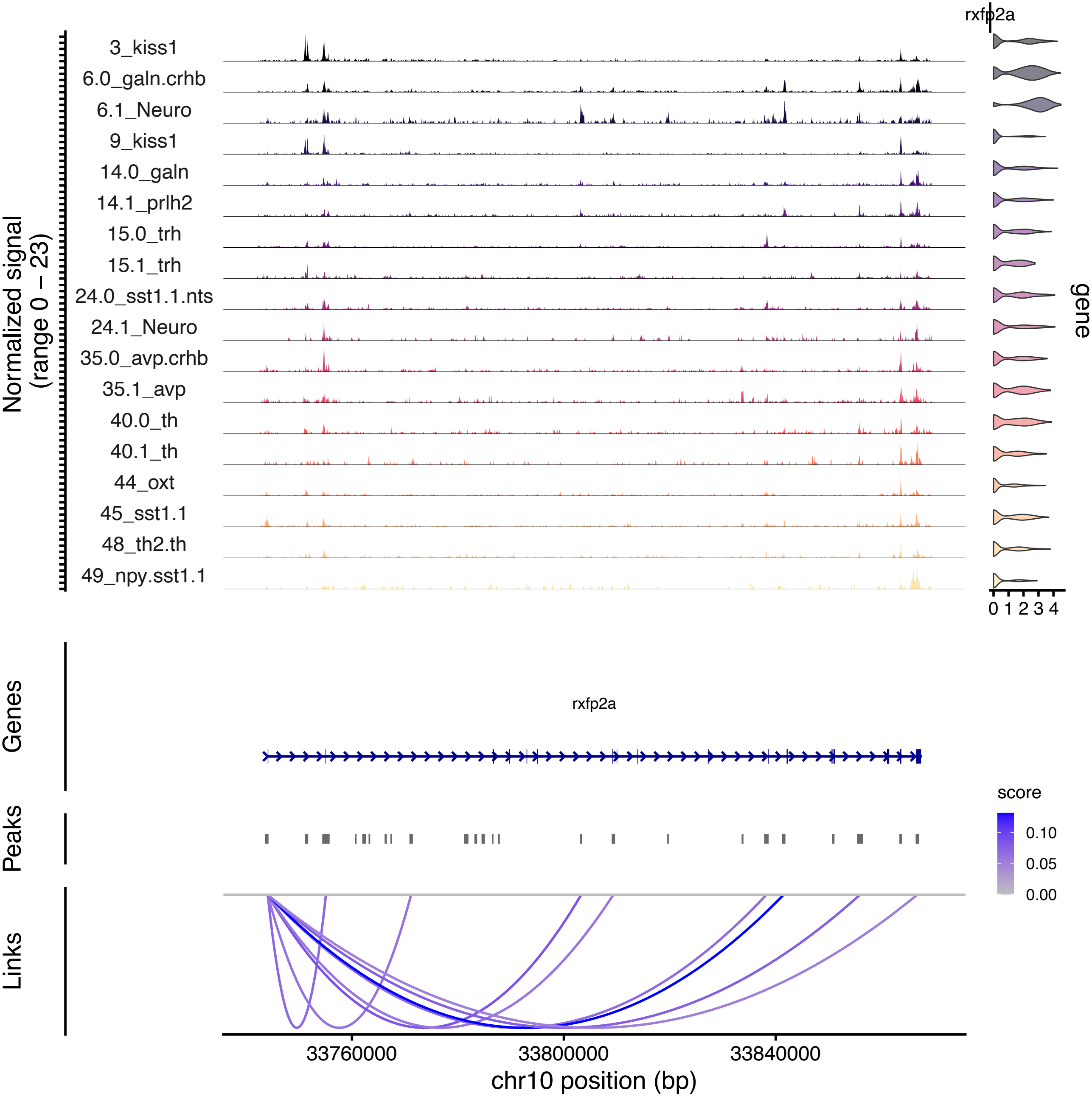

rxfp2a
Normalized signal
(range 0 – 23)
3_kiss1
6.0_galn.crhb
6.1_Neuro
9_kiss1
14.0_galn
14.1_prlh2
15.0_trh
15.1_trh
24.0_sst1.1.nts
24.1_Neuro
35.0_avp.crhb
35.1_avp
40.0_th
40.1_th
44_oxt
45_sst1.1
48_th2.th
49_npy.sst1.1
gene
0 1 2 3 4
Genes
rxfp2a
Peaks
score
0.10
0.05
0.00
Links
33760000
33800000
33840000
chr10 position (bp)

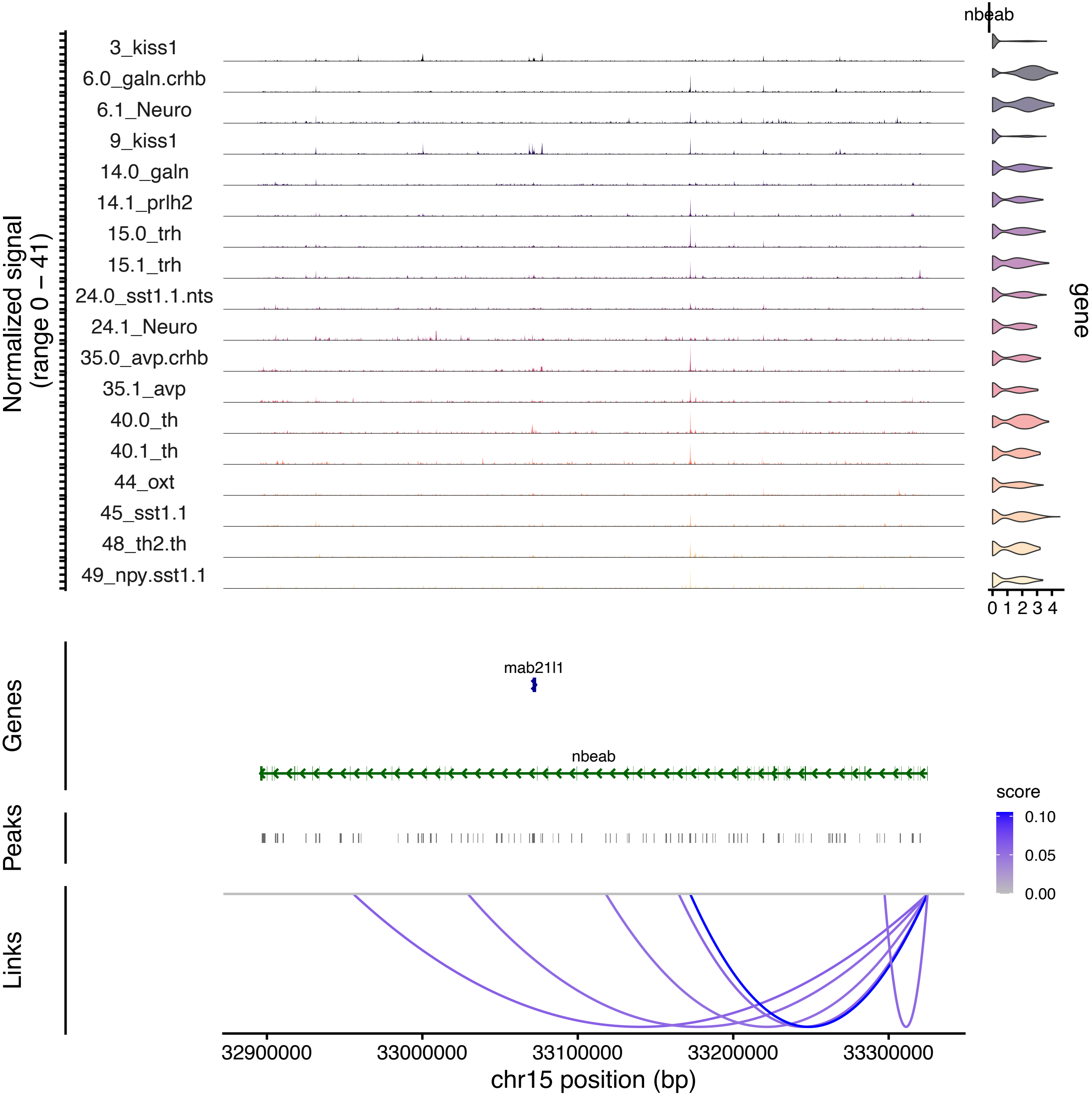

nbeab
Normalized signal
(range 0 – 41)
3_kiss1
6.0_galn.crhb
6.1_Neuro
9_kiss1
14.0_galn
14.1_prlh2
15.0_trh
15.1_trh
24.0_sst1.1.nts
24.1_Neuro
35.0_avp.crhb
35.1_avp
40.0_th
40.1_th
44_oxt
45_sst1.1
48_th2.th
49_npy.sst1.1
gene
0 1 2 3 4
Genes
mab21l1
nbeab
Peaks
score
0.10
0.05
0.00
Links
32900000
33000000
33100000
33200000
33300000
chr15 position (bp)

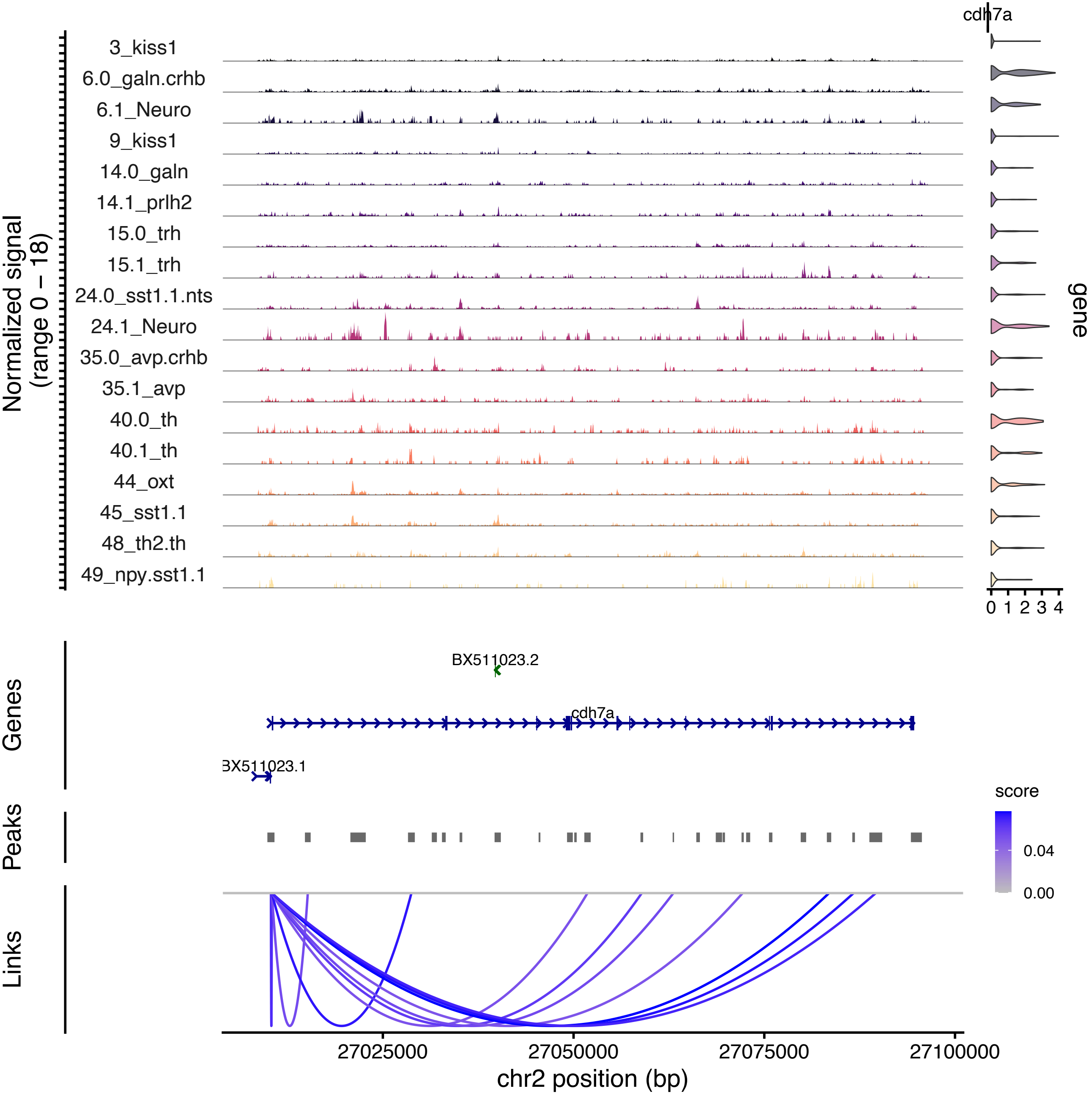

cdh7a
Normalized signal
(range 0 – 18)
3_kiss1
6.0_galn.crhb
6.1_Neuro
9_kiss1
14.0_galn
14.1_prlh2
15.0_trh
15.1_trh
24.0_sst1.1.nts
24.1_Neuro
35.0_avp.crhb
35.1_avp
40.0_th
40.1_th
44_oxt
45_sst1.1
48_th2.th
49_npy.sst1.1
gene
0 1 2 3 4
Genes
BX511023.2
cdh7a
BX511023.1
Peaks
score
0.04
0.00
Links
27025000 27050000 27075000 27100000
chr2 position (bp)

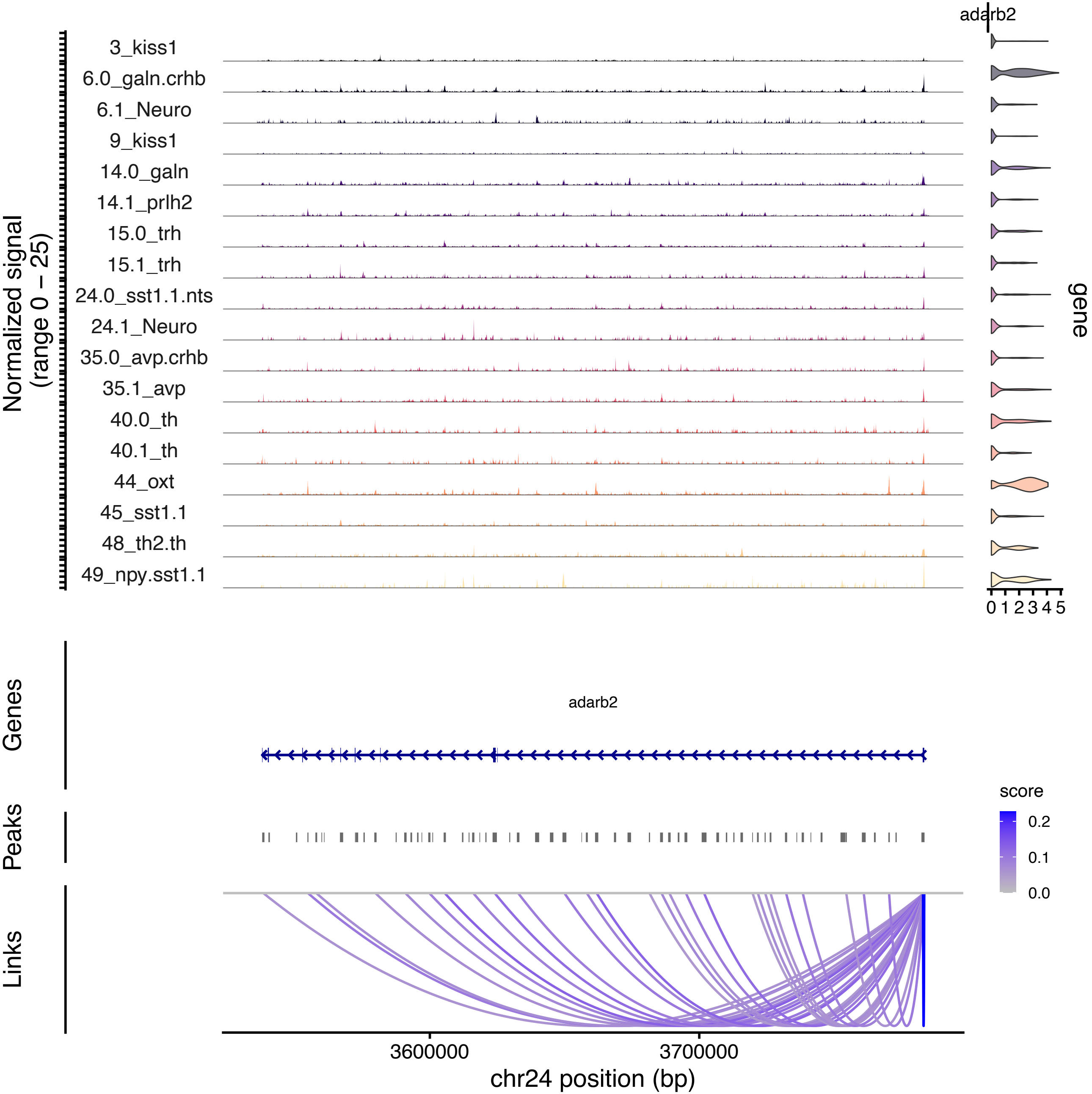

adarb2
Normalized signal
(range 0 – 25)
3_kiss1
6.0_galn.crhb
6.1_Neuro
9_kiss1
14.0_galn
14.1_prlh2
15.0_trh
15.1_trh
24.0_sst1.1.nts
24.1_Neuro
35.0_avp.crhb
35.1_avp
40.0_th
40.1_th
44_oxt
45_sst1.1
48_th2.th
49_npy.sst1.1
gene
0 1 2 3 4 5
Genes
adarb2
Peaks
score
0.2
0.1
0.0
Links
3600000
3700000
chr24 position (bp)

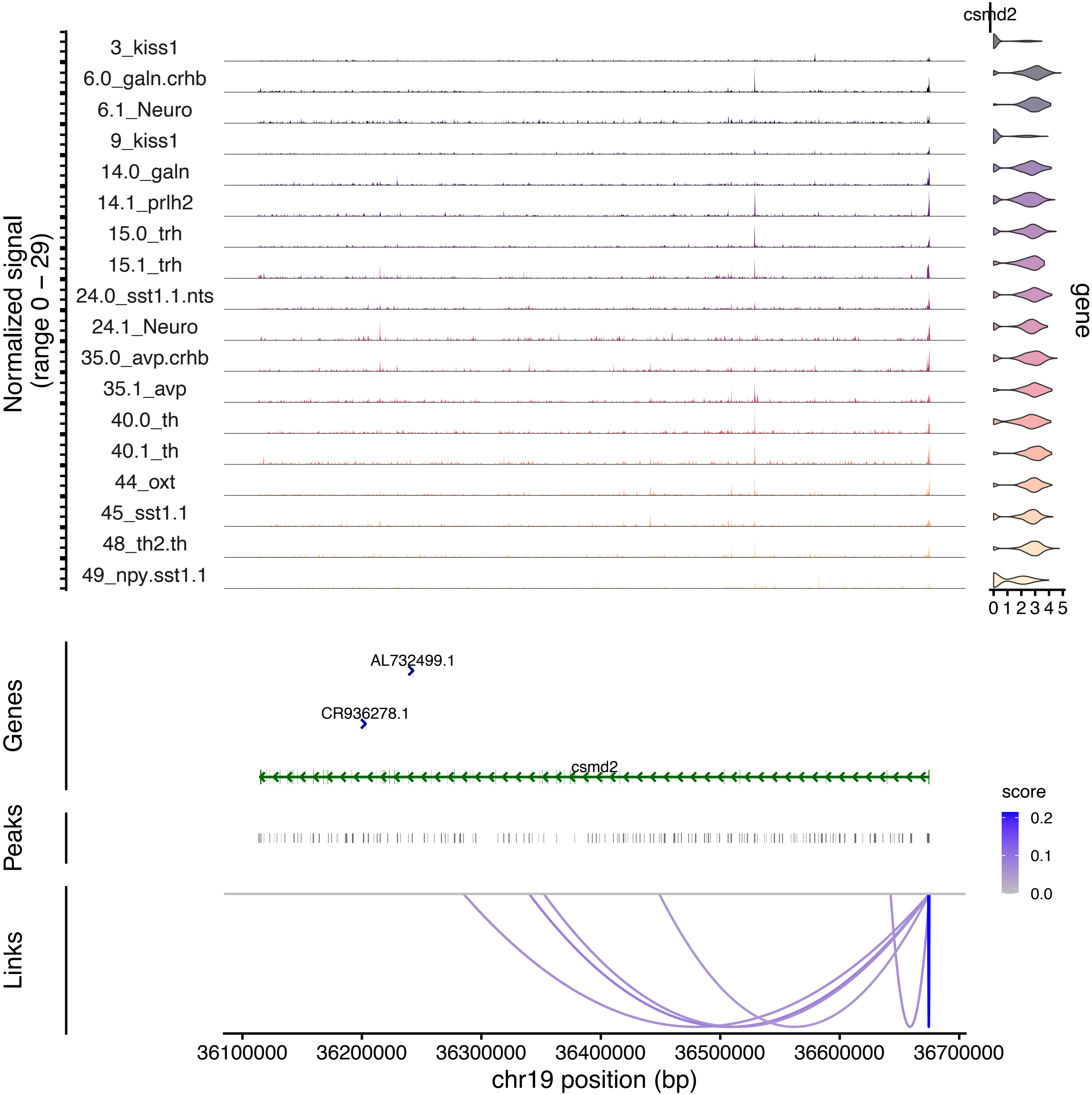

csmd2
Normalized signal
(range 0 – 29)
3_kiss1
6.0_galn.crhb
6.1_Neuro
9_kiss1
14.0_galn
14.1_prlh2
15.0_trh
15.1_trh
24.0_sst1.1.nts
24.1_Neuro
35.0_avp.crhb
35.1_avp
40.0_th
40.1_th
44_oxt
45_sst1.1
48_th2.th
49_npy.sst1.1
gene
0 1 2 3 4 5
Genes
AL732499.1
CR936278.1
csmd2
Peaks
Links
score
0.2
0.1
0.0
36100000 36200000 36300000 36400000 36500000 36600000 36700000
chr19 position (bp)

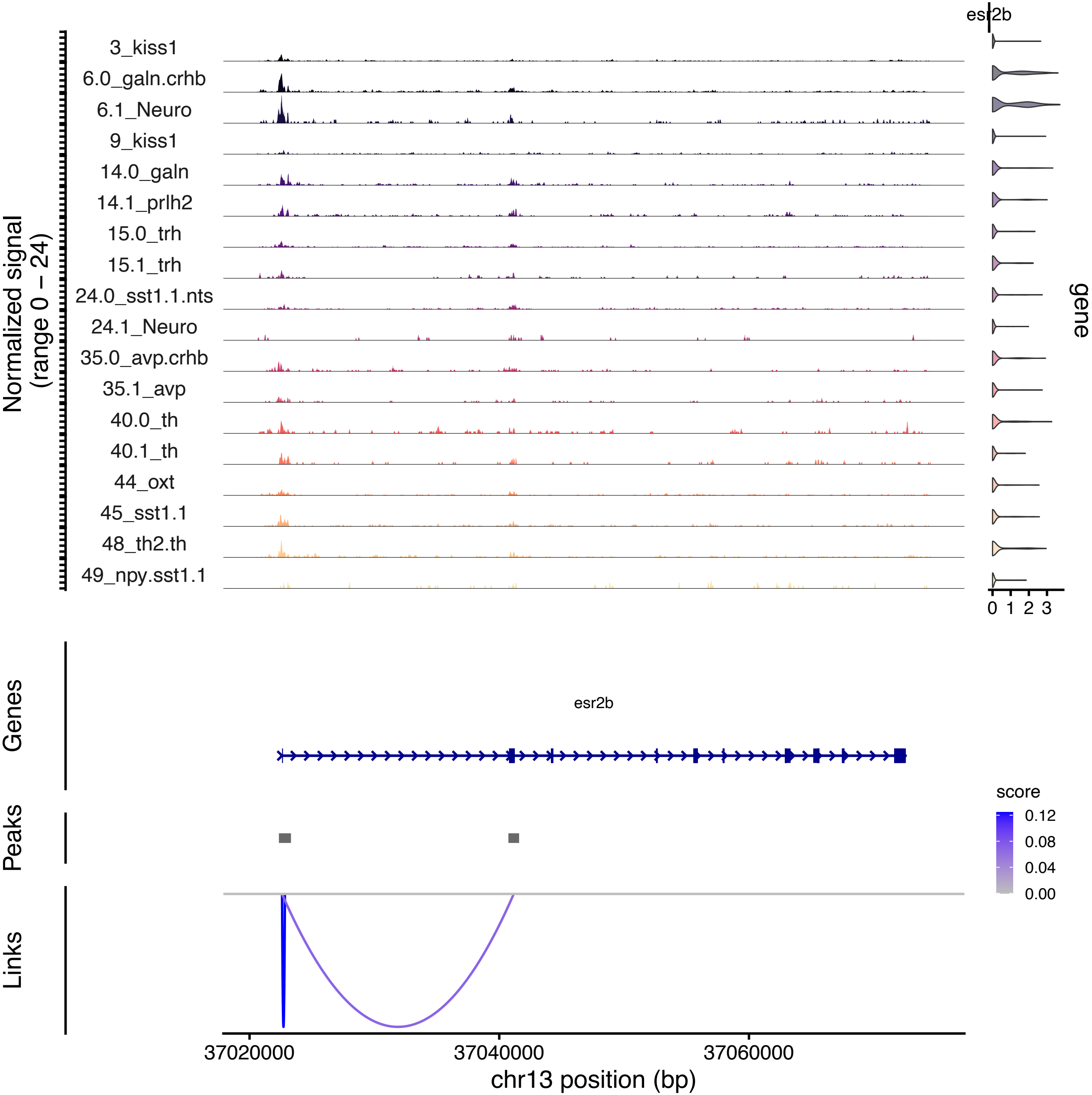

Normalized signal
(range 0 – 24)
3_kiss1
6.0_galn.crhb
6.1_Neuro
9_kiss1
14.0_galn
14.1_prlh2
15.0_trh
15.1_trh
24.0_sst1.1.nts
24.1_Neuro
35.0_avp.crhb
35.1_avp
40.0_th
40.1_th
44_oxt
45_sst1.1
48_th2.th
49_npy.sst1.1
esr2b
gene
0 1 2 3
Genes
esr2b
Peaks
Links
score
0.12
0.08
0.04
0.00
37020000
37040000
37060000
chr13 position (bp)

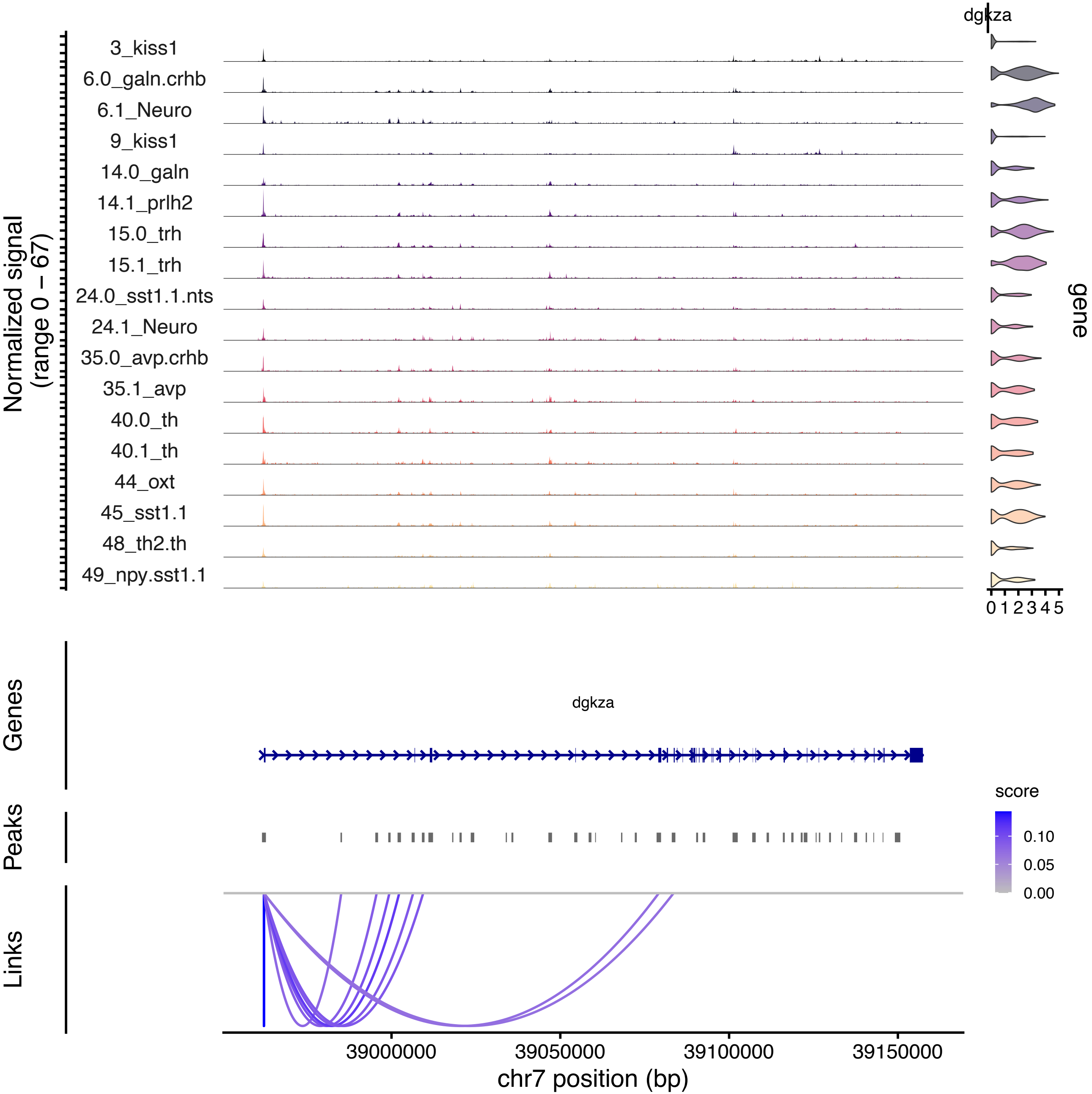

Normalized signal
(range 0 – 67)
3_kiss1
6.0_galn.crhb
6.1_Neuro
9_kiss1
14.0_galn
14.1_prlh2
15.0_trh
15.1_trh
24.0_sst1.1.nts
24.1_Neuro
35.0_avp.crhb
35.1_avp
40.0_th
40.1_th
44_oxt
45_sst1.1
48_th2.th
49_npy.sst1.1
dgkza
gene
0 1 2 3 4 5
Genes
dgkza
Peaks
score
0.10
0.05
0.00
Links
39000000
39050000
39100000
39150000
chr7 position (bp)

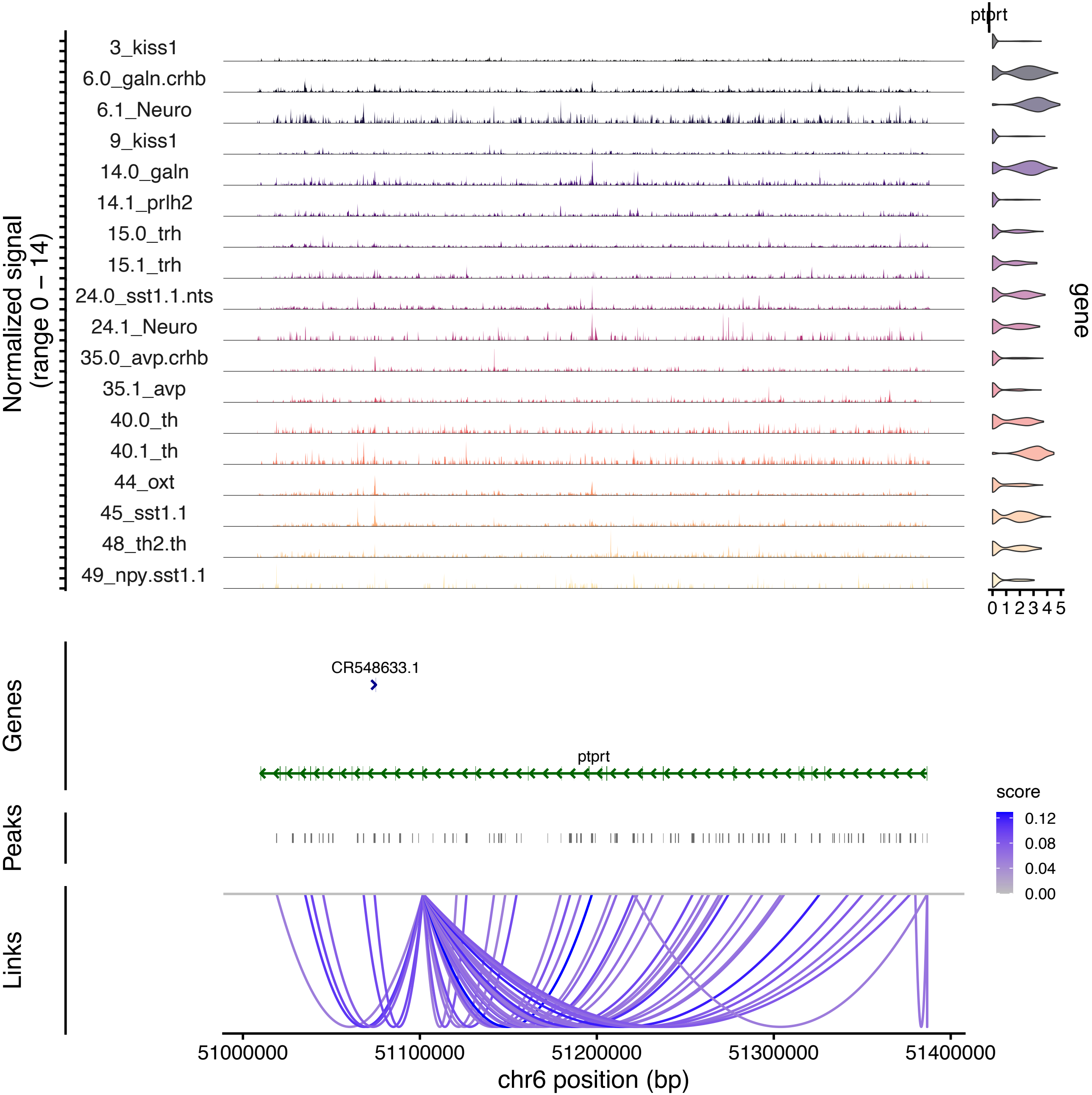

ptprt
Normalized signal
(range 0 – 14)
3_kiss1
6.0_galn.crhb
6.1_Neuro
9_kiss1
14.0_galn
14.1_prlh2
15.0_trh
15.1_trh
24.0_sst1.1.nts
24.1_Neuro
35.0_avp.crhb
35.1_avp
40.0_th
40.1_th
44_oxt
45_sst1.1
48_th2.th
49_npy.sst1.1
gene
0 1 2 3 4 5
Genes
CR548633.1
ptprt
Peaks
score
0.12
0.08
0.04
0.00
Links
51000000
51100000
51200000
51300000
51400000
chr6 position (bp)

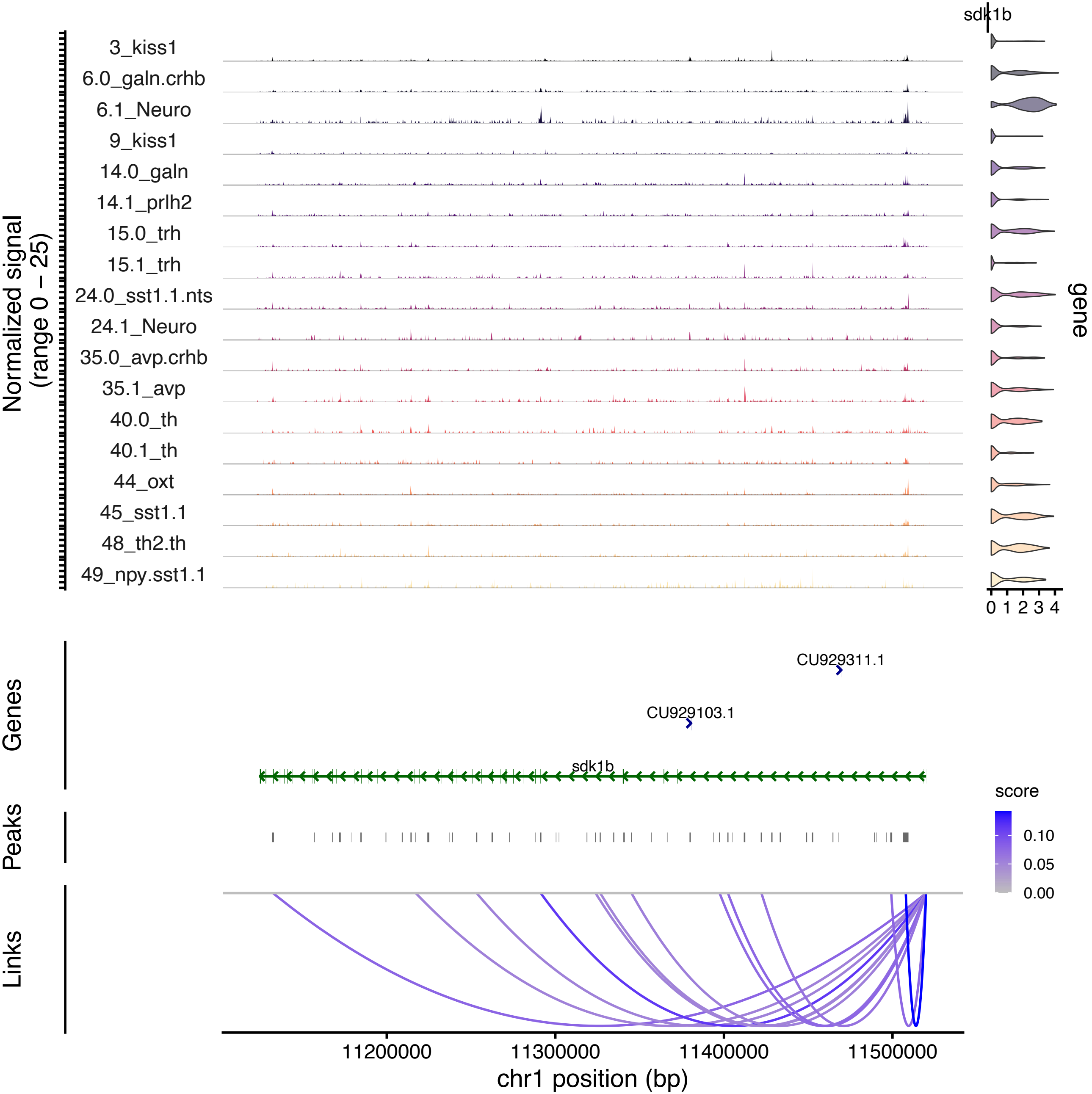

Normalized signal
(range 0 – 25)
3_kiss1
6.0_galn.crhb
6.1_Neuro
9_kiss1
14.0_galn
14.1_prlh2
15.0_trh
15.1_trh
24.0_sst1.1.nts
24.1_Neuro
35.0_avp.crhb
35.1_avp
40.0_th
40.1_th
44_oxt
45_sst1.1
48_th2.th
49_npy.sst1.1
sdk1b
gene
0 1 2 3 4
Genes
CU929311.1
CU929103.1
sdk1b
Peaks
Links
score
0.10
0.05
0.00
11200000 11300000 11400000 11500000
chr1 position (bp)

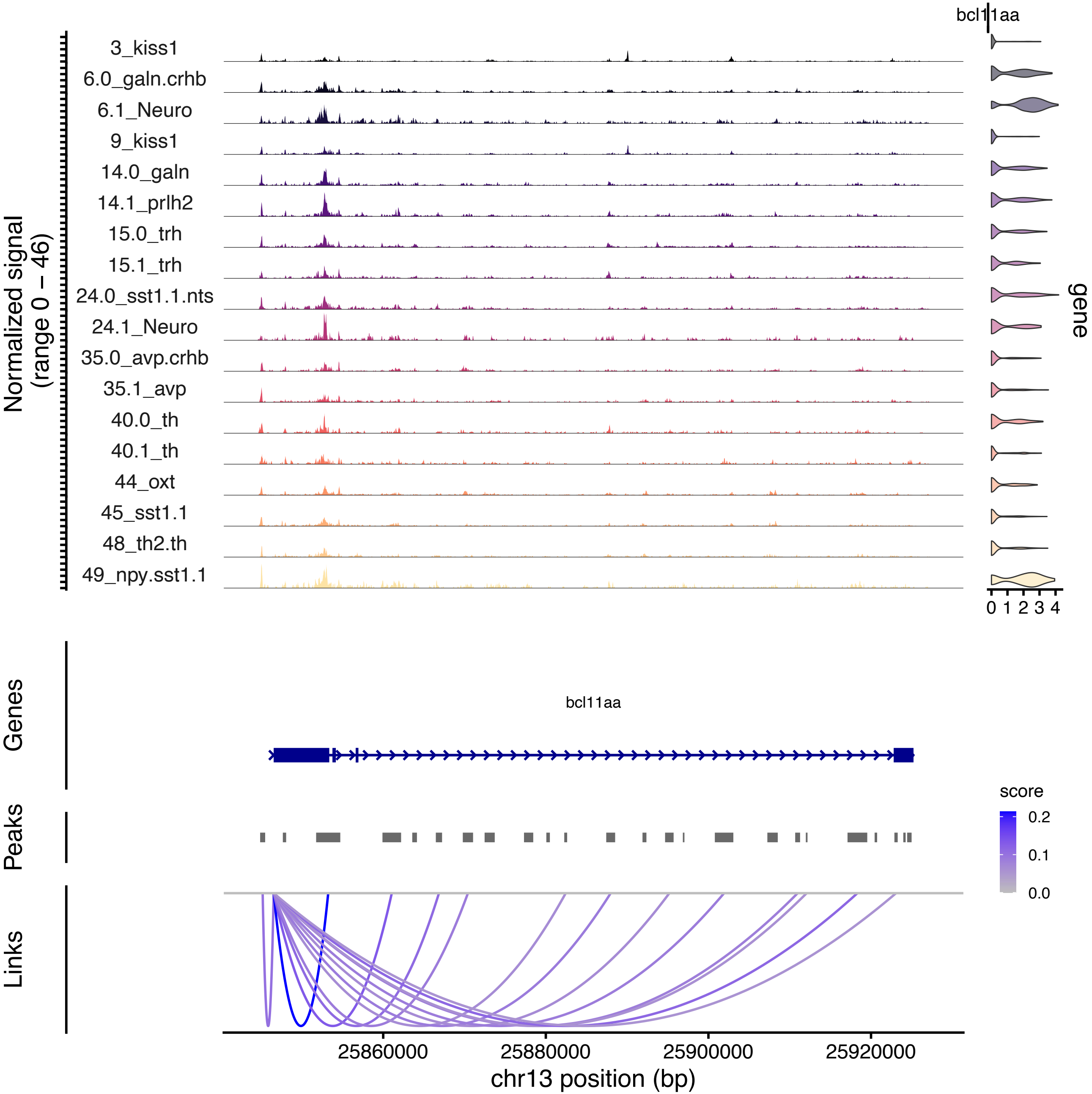

bcl11aa
Normalized signal
(range 0 – 46)
3_kiss1
6.0_galn.crhb
6.1_Neuro
9_kiss1
14.0_galn
14.1_prlh2
15.0_trh
15.1_trh
24.0_sst1.1.nts
24.1_Neuro
35.0_avp.crhb
35.1_avp
40.0_th
40.1_th
44_oxt
45_sst1.1
48_th2.th
49_npy.sst1.1
gene
0 1 2 3 4
Genes
bcl11aa
Peaks
score
0.2
0.1
0.0
Links
25860000
25880000
25900000
25920000
chr13 position (bp)

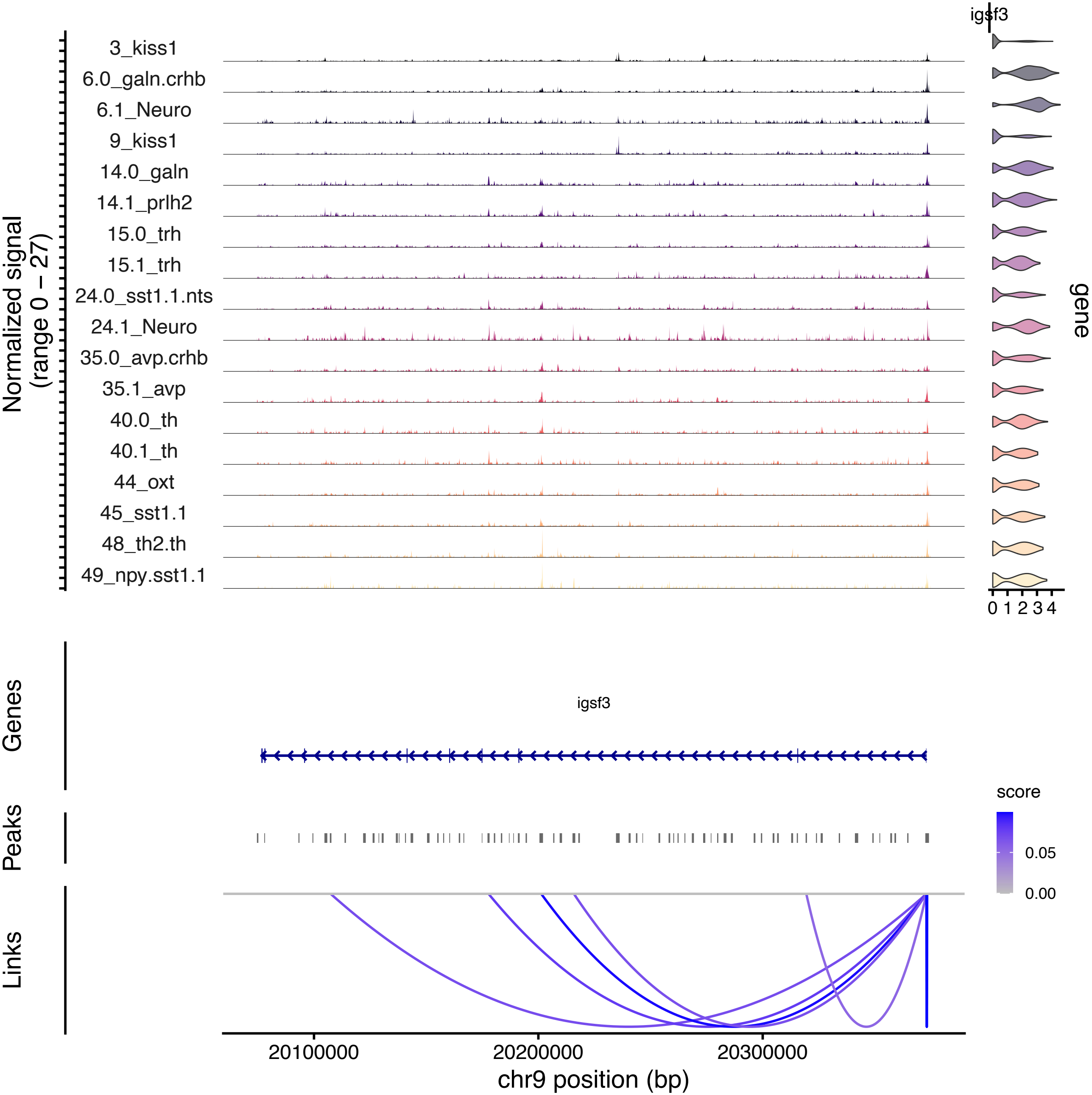

Normalized signal
(range 0 – 27)
3_kiss1
6.0_galn.crhb
6.1_Neuro
9_kiss1
14.0_galn
14.1_prlh2
15.0_trh
15.1_trh
24.0_sst1.1.nts
24.1_Neuro
35.0_avp.crhb
35.1_avp
40.0_th
40.1_th
44_oxt
45_sst1.1
48_th2.th
49_npy.sst1.1
igsf3
gene
0 1 2 3 4
Genes
igsf3
Peaks
Links
score
0.05
0.00
20100000
20200000
20300000
chr9 position (bp)

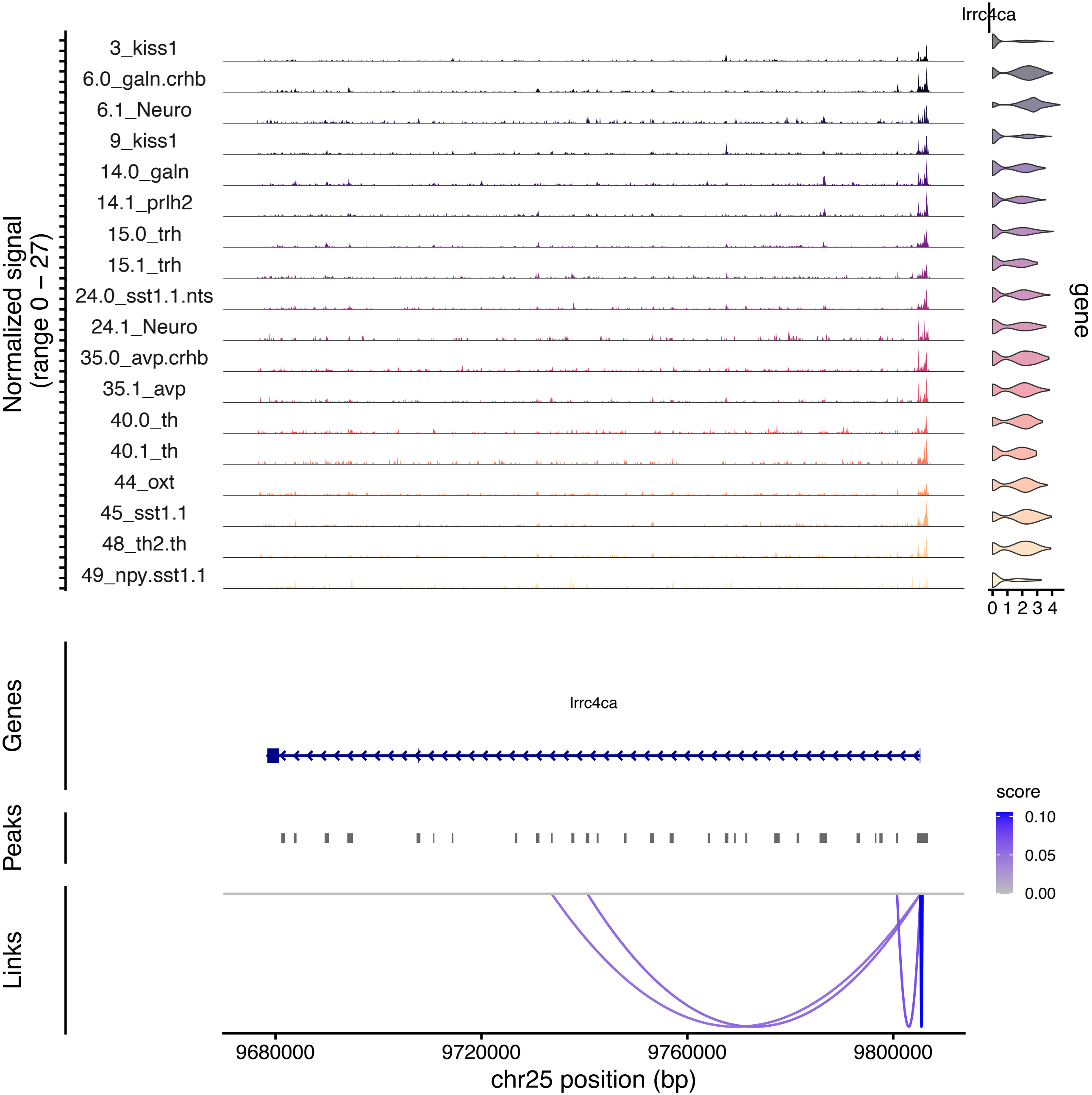

lrrc4ca
Normalized signal
(range 0 – 27)
3_kiss1
6.0_galn.crhb
6.1_Neuro
9_kiss1
14.0_galn
14.1_prlh2
15.0_trh
15.1_trh
24.0_sst1.1.nts
24.1_Neuro
35.0_avp.crhb
35.1_avp
40.0_th
40.1_th
44_oxt
45_sst1.1
48_th2.th
49_npy.sst1.1
gene
0 1 2 3 4
Genes
lrrc4ca
Peaks
score
0.10
0.05
0.00
Links
9680000
9720000
9760000
9800000
chr25 position (bp)

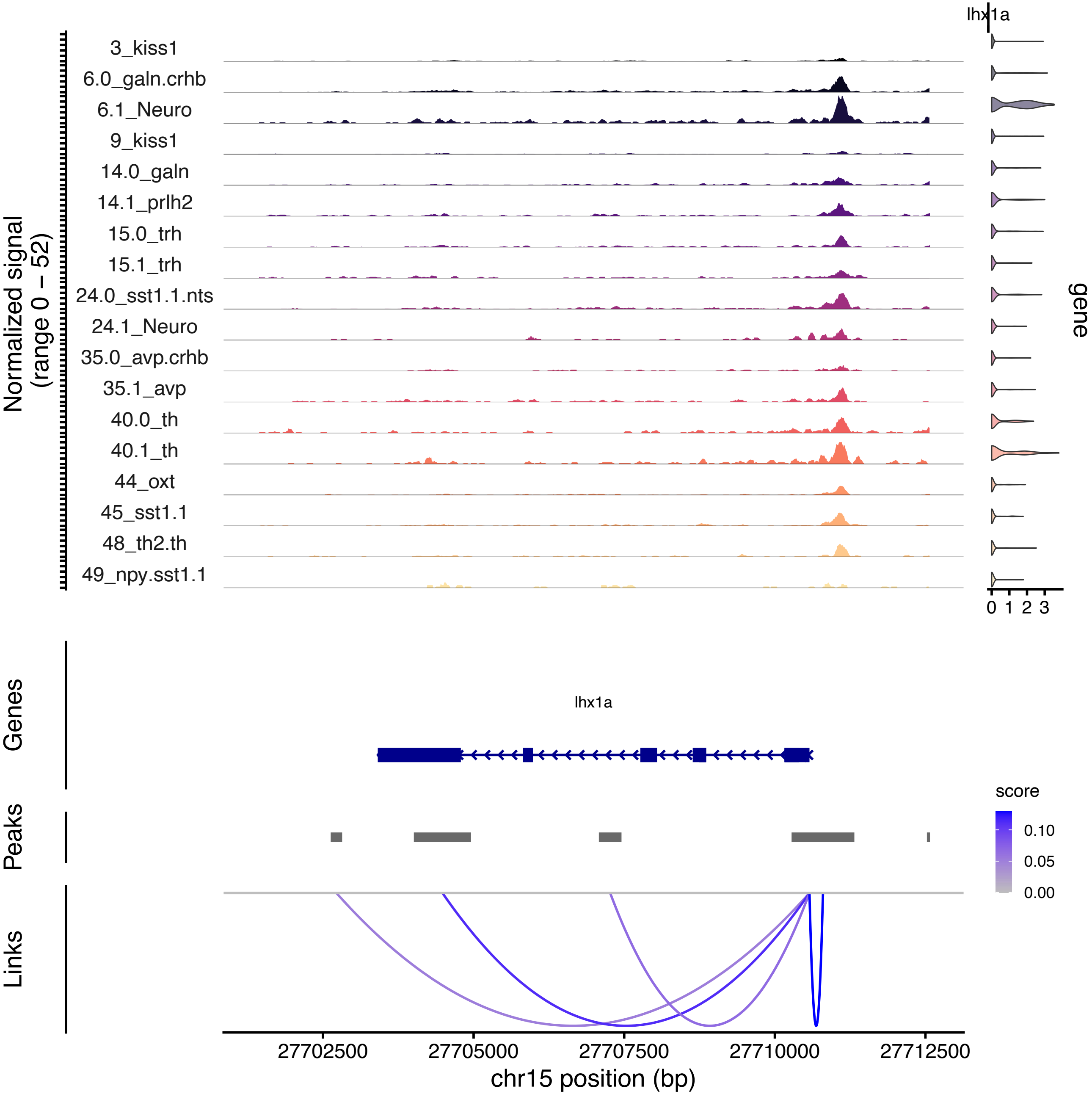

lhx1a
Normalized signal
(range 0 – 52)
3_kiss1
6.0_galn.crhb
6.1_Neuro
9_kiss1
14.0_galn
14.1_prlh2
15.0_trh
15.1_trh
24.0_sst1.1.nts
24.1_Neuro
35.0_avp.crhb
35.1_avp
40.0_th
40.1_th
44_oxt
45_sst1.1
48_th2.th
49_npy.sst1.1
0 1 2 3
gene
Genes
lhx1a
Peaks
score
0.10
0.05
0.00
Links
27702500 27705000 27707500 27710000 27712500
chr15 position (bp)

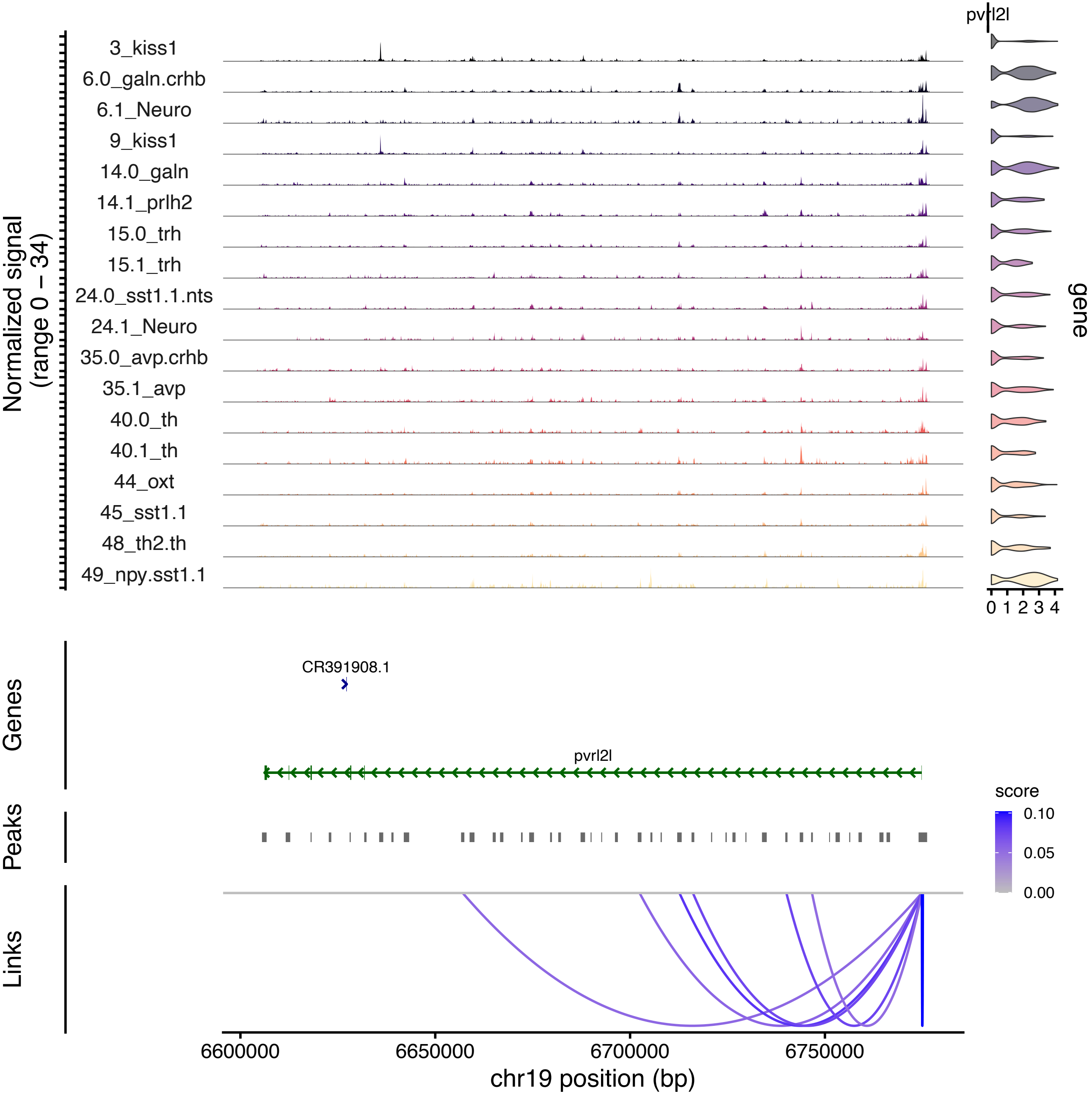

pvrl2l
Normalized signal
(range 0 – 34)
3_kiss1
6.0_galn.crhb
6.1_Neuro
9_kiss1
14.0_galn
14.1_prlh2
15.0_trh
15.1_trh
24.0_sst1.1.nts
24.1_Neuro
35.0_avp.crhb
35.1_avp
40.0_th
40.1_th
44_oxt
45_sst1.1
48_th2.th
49_npy.sst1.1
gene
0 1 2 3 4
Genes
CR391908.1
pvrl2l
Peaks
score
0.10
0.05
0.00
Links
6600000
6650000
6700000
6750000
chr19 position (bp)

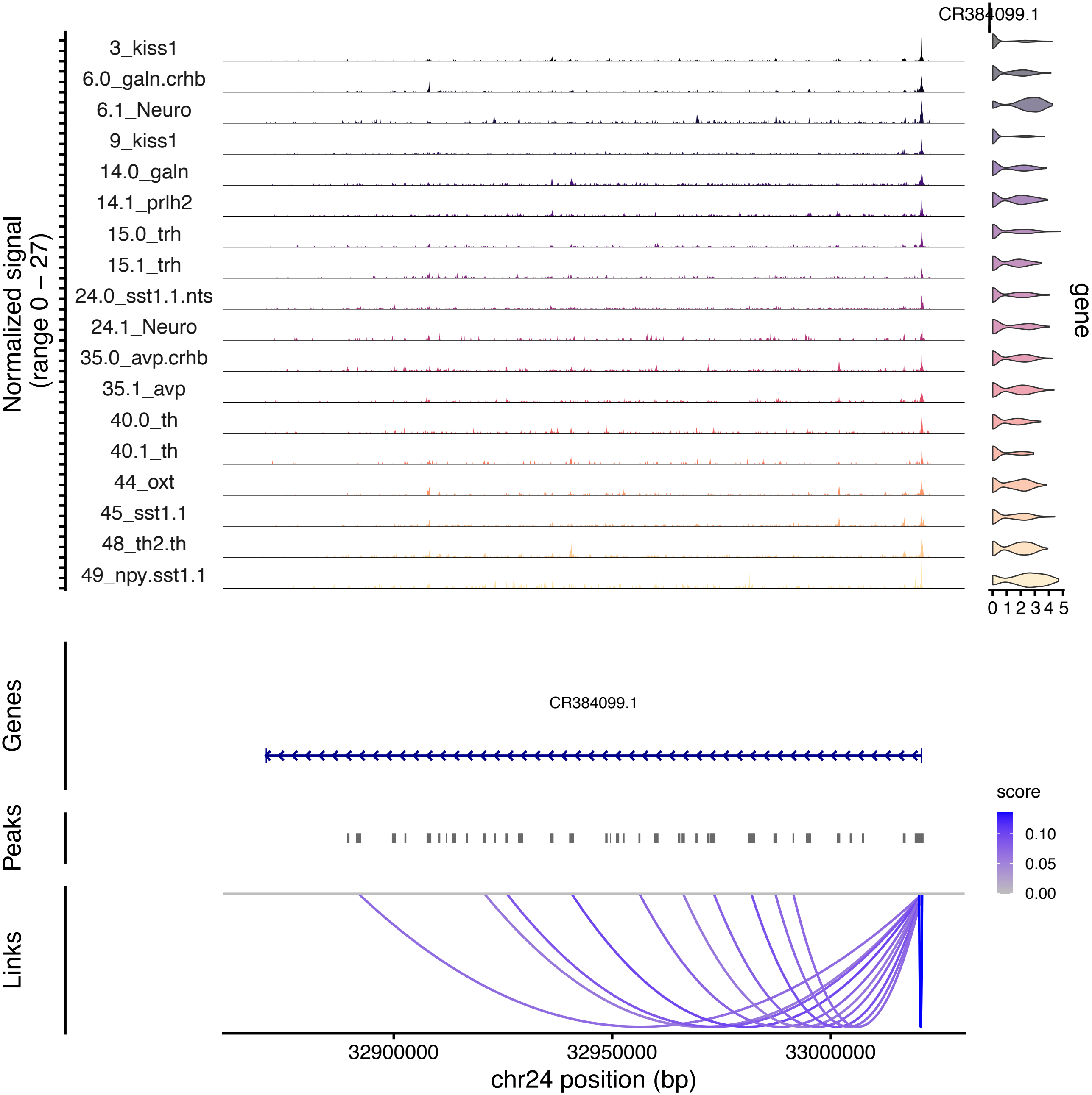

CR384099.1
Normalized signal
(range 0 – 27)
3_kiss1
6.0_galn.crhb
6.1_Neuro
9_kiss1
14.0_galn
14.1_prlh2
15.0_trh
15.1_trh
24.0_sst1.1.nts
24.1_Neuro
35.0_avp.crhb
35.1_avp
40.0_th
40.1_th
44_oxt
45_sst1.1
48_th2.th
49_npy.sst1.1
0 1 2 3 4 5
gene
Genes
CR384099.1
Peaks
score
0.10
0.05
0.00
Links
32900000
32950000
33000000
chr24 position (bp)

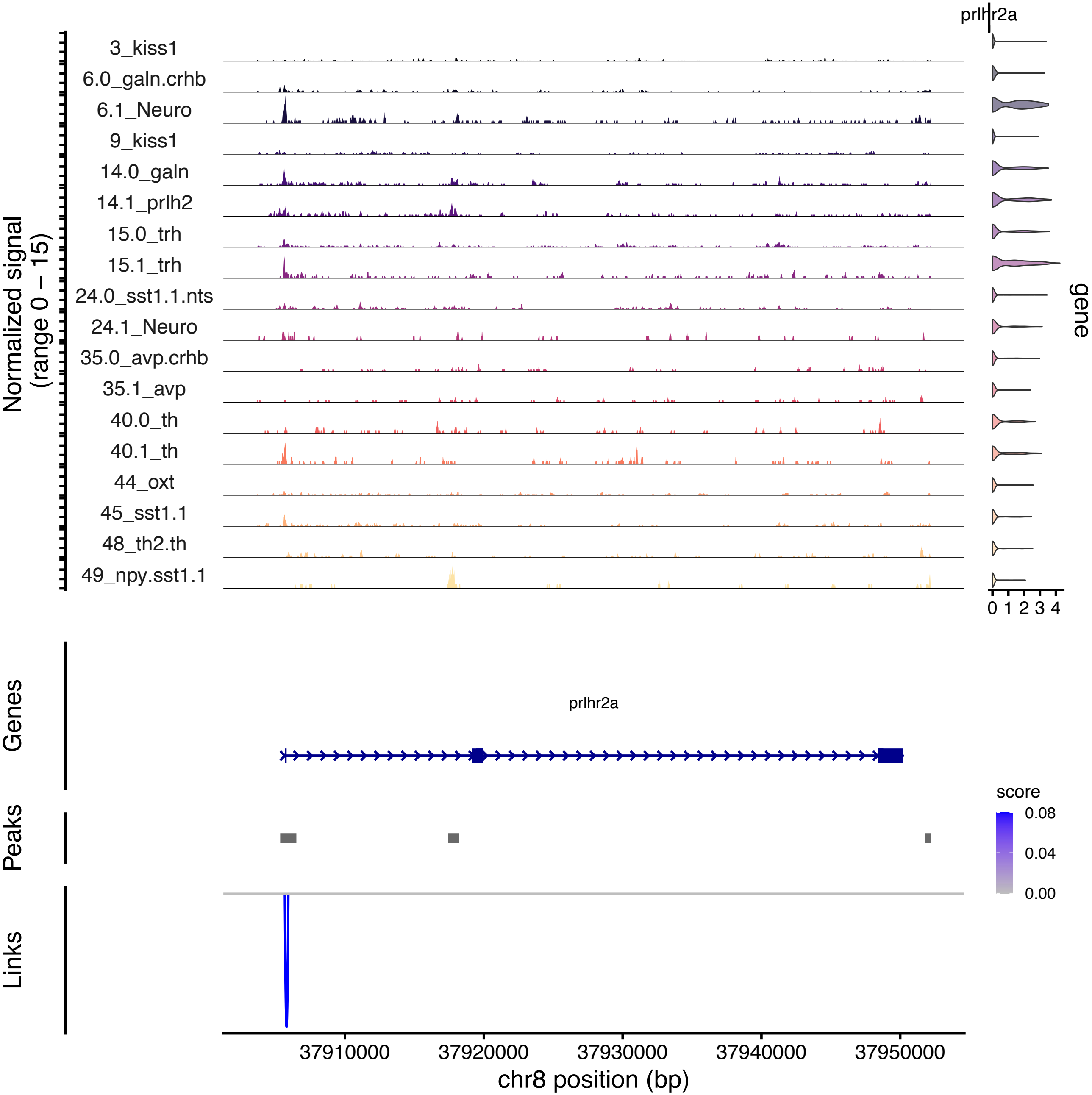

prlhr2a
Normalized signal
(range 0 – 15)
3_kiss1
6.0_galn.crhb
6.1_Neuro
9_kiss1
14.0_galn
14.1_prlh2
15.0_trh
15.1_trh
24.0_sst1.1.nts
24.1_Neuro
35.0_avp.crhb
35.1_avp
40.0_th
40.1_th
44_oxt
45_sst1.1
48_th2.th
49_npy.sst1.1
gene
0 1 2 3 4
Genes
prlhr2a
Peaks
score
0.08
0.04
0.00
Links
37910000 37920000 37930000 37940000 37950000
chr8 position (bp)

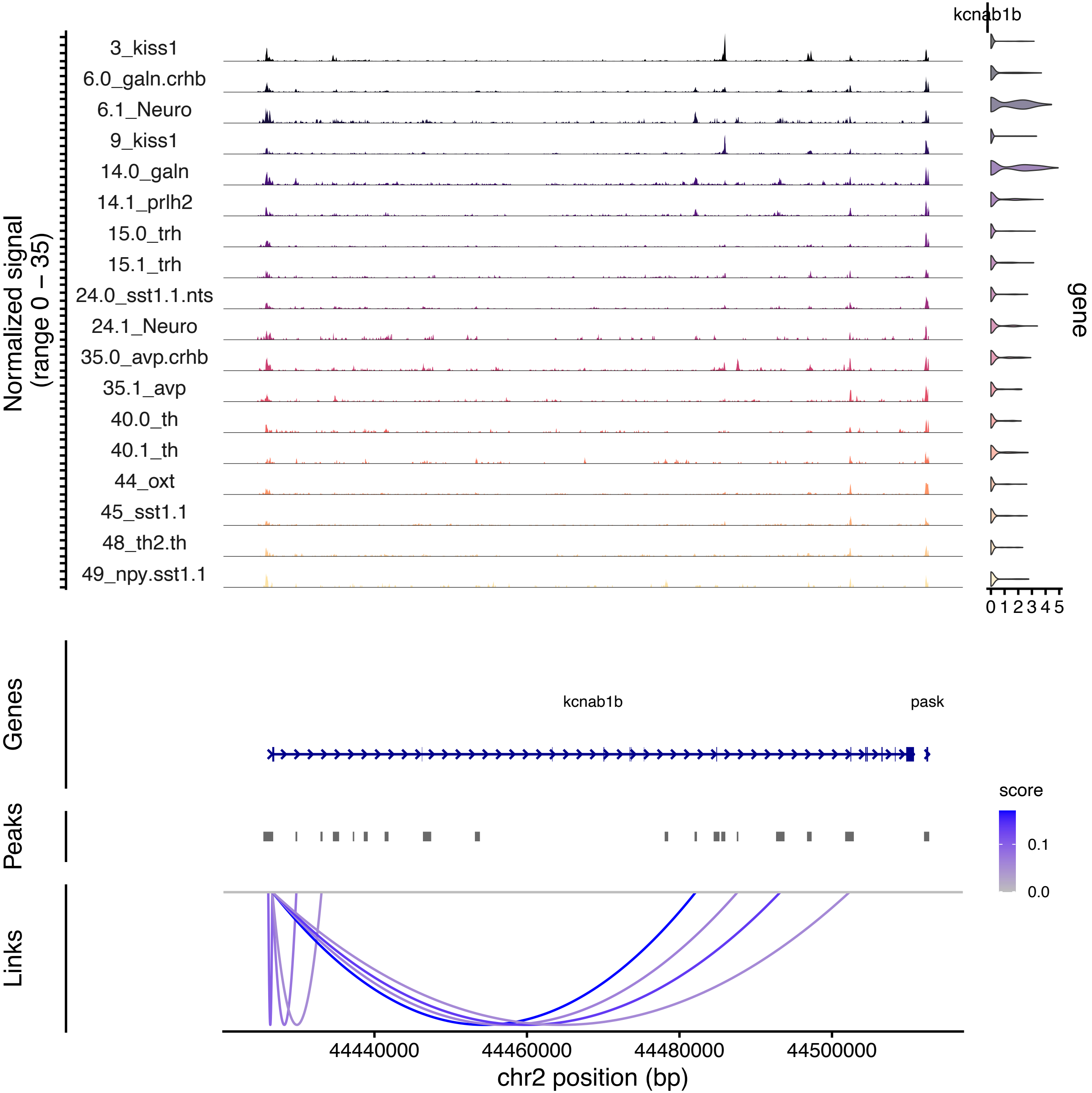

kcnab1b
Normalized signal
(range 0 – 35)
3_kiss1
6.0_galn.crhb
6.1_Neuro
9_kiss1
14.0_galn
14.1_prlh2
15.0_trh
15.1_trh
24.0_sst1.1.nts
24.1_Neuro
35.0_avp.crhb
35.1_avp
40.0_th
40.1_th
44_oxt
45_sst1.1
48_th2.th
49_npy.sst1.1
gene
0 1 2 3 4 5
Genes
kcnab1b
pask
Peaks
Links
score
0.1
0.0
44440000
44460000
44480000
44500000
chr2 position (bp)

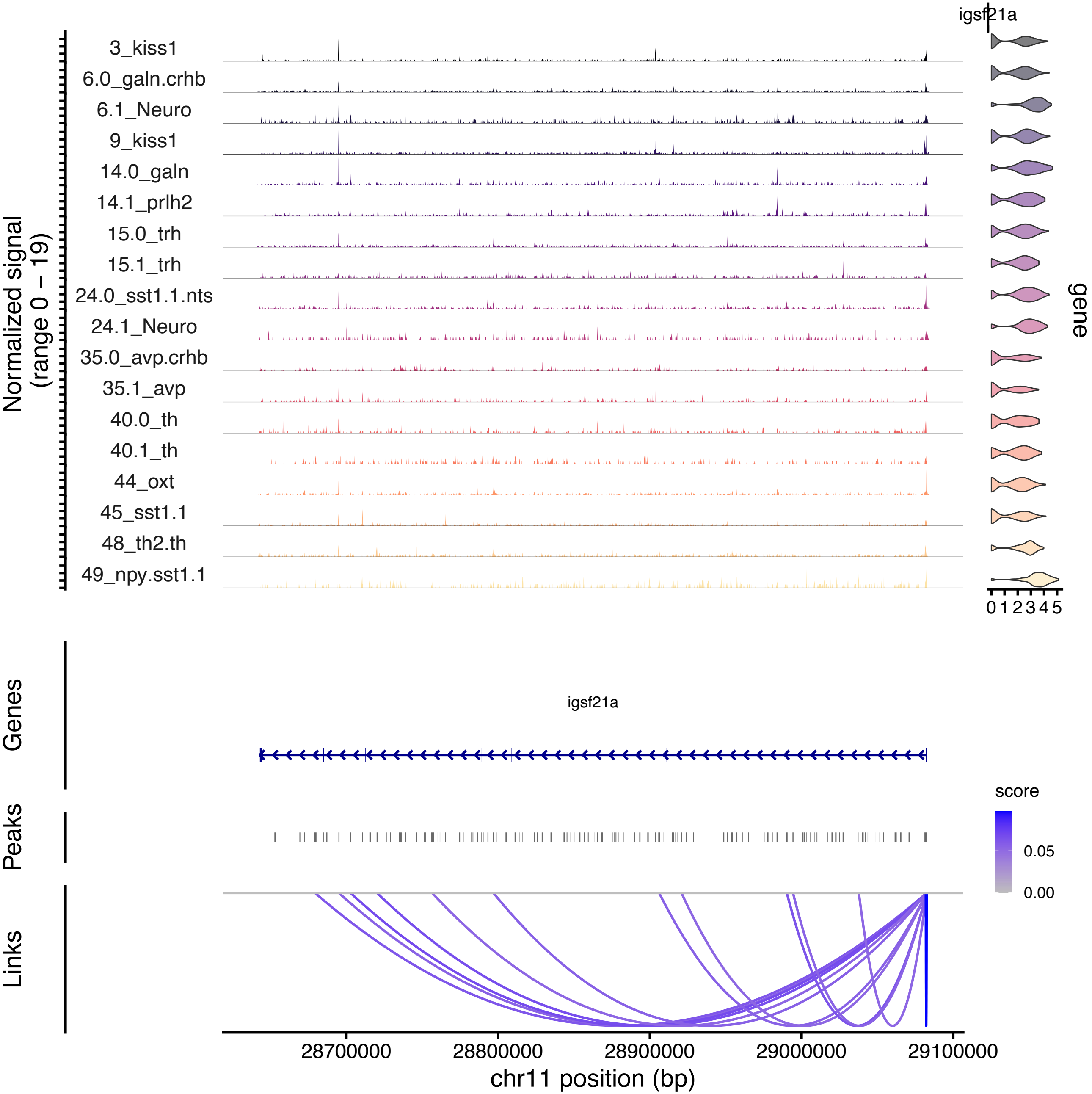

igsf21a
Normalized signal
(range 0 – 19)
3_kiss1
6.0_galn.crhb
6.1_Neuro
9_kiss1
14.0_galn
14.1_prlh2
15.0_trh
15.1_trh
24.0_sst1.1.nts
24.1_Neuro
35.0_avp.crhb
35.1_avp
40.0_th
40.1_th
44_oxt
45_sst1.1
48_th2.th
49_npy.sst1.1
gene
0 1 2 3 4 5
Genes
igsf21a
Peaks
Links
score
0.05
0.00
28700000
28800000
28900000
29000000
29100000
chr11 position (bp)

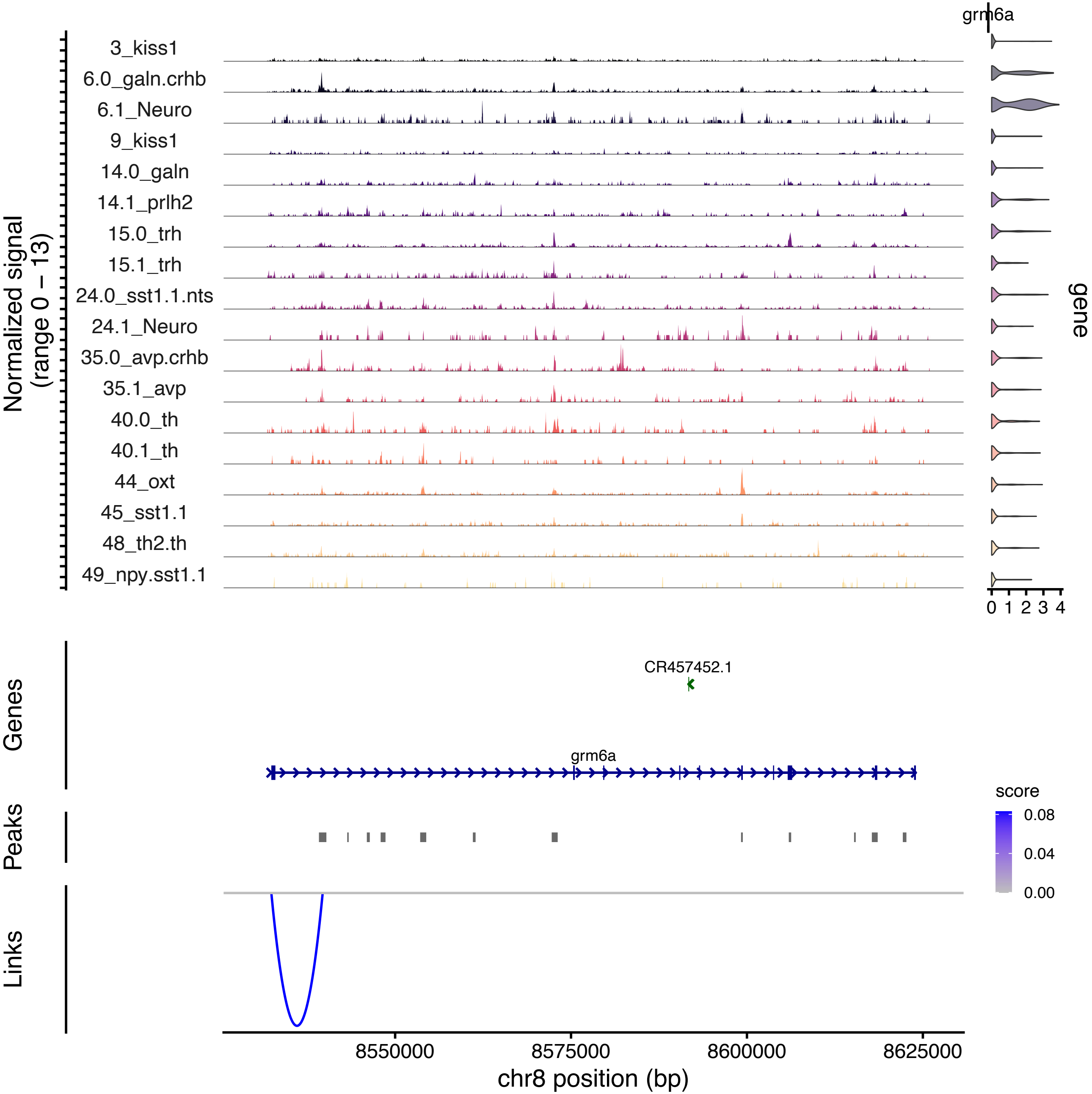

Normalized signal
(range 0 – 13)
3_kiss1
6.0_galn.crhb
6.1_Neuro
9_kiss1
14.0_galn
14.1_prlh2
15.0_trh
15.1_trh
24.0_sst1.1.nts
24.1_Neuro
35.0_avp.crhb
35.1_avp
40.0_th
40.1_th
44_oxt
45_sst1.1
48_th2.th
49_npy.sst1.1
grm6a
gene
0 1 2 3 4
Genes
CR457452.1
grm6a
Peaks
Links
score
0.08
0.04
0.00
8550000 8575000 8600000 8625000
chr8 position (bp)

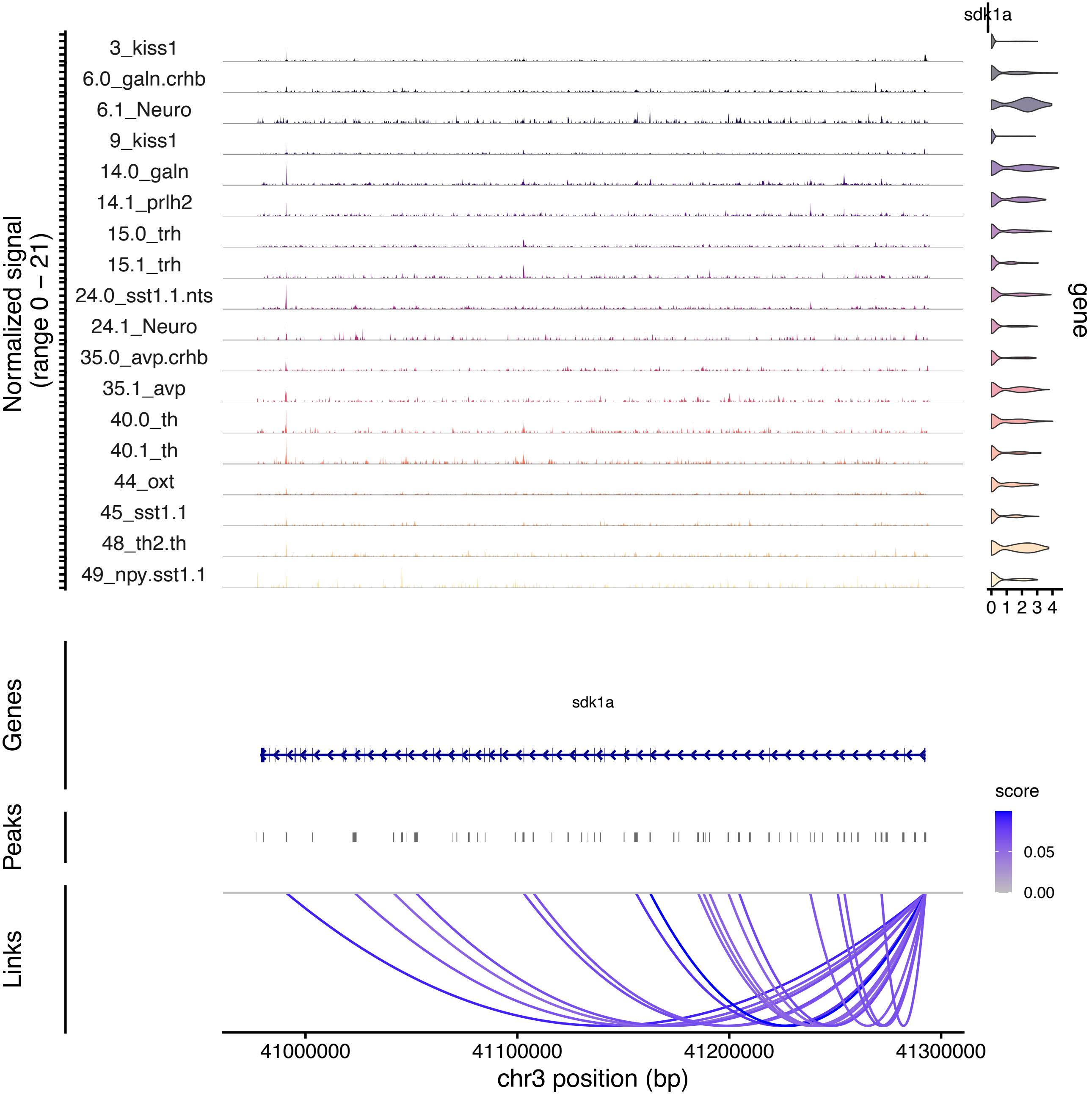

sdk1a
Normalized signal
(range 0 – 21)
3_kiss1
6.0_galn.crhb
6.1_Neuro
9_kiss1
14.0_galn
14.1_prlh2
15.0_trh
15.1_trh
24.0_sst1.1.nts
24.1_Neuro
35.0_avp.crhb
35.1_avp
40.0_th
40.1_th
44_oxt
45_sst1.1
48_th2.th
49_npy.sst1.1
gene
0 1 2 3 4
Genes
sdk1a
Peaks
Links
score
0.05
0.00
41000000
41100000
41200000
41300000
chr3 position (bp)

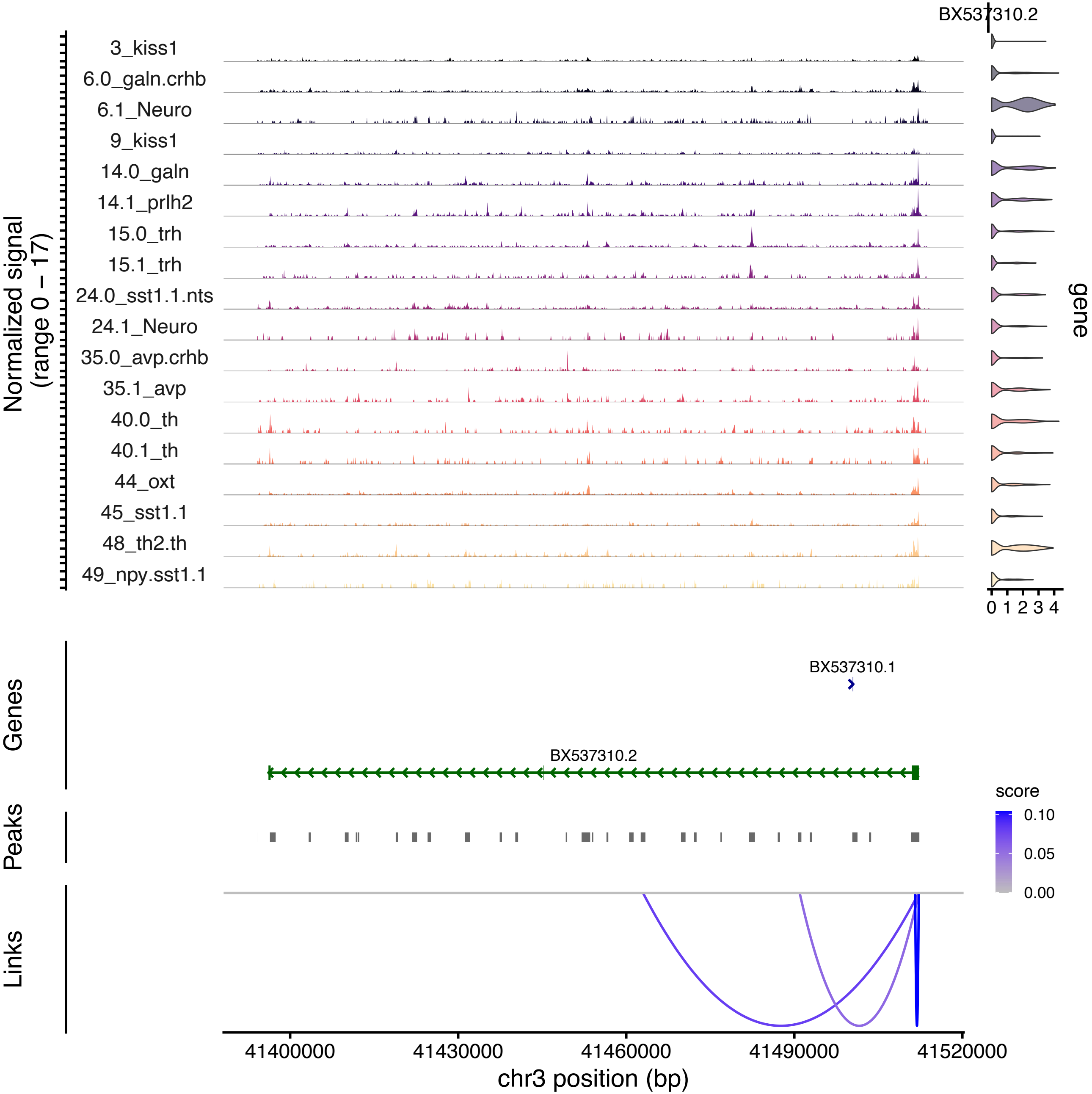

BX537310.2
Normalized signal
(range 0 – 17)
3_kiss1
6.0_galn.crhb
6.1_Neuro
9_kiss1
14.0_galn
14.1_prlh2
15.0_trh
15.1_trh
24.0_sst1.1.nts
24.1_Neuro
35.0_avp.crhb
35.1_avp
40.0_th
40.1_th
44_oxt
45_sst1.1
48_th2.th
49_npy.sst1.1
gene
0 1 2 3 4
Genes
BX537310.1
BX537310.2
Peaks
score
0.10
0.05
0.00
Links
41400000
41430000
41460000
41490000
41520000
chr3 position (bp)

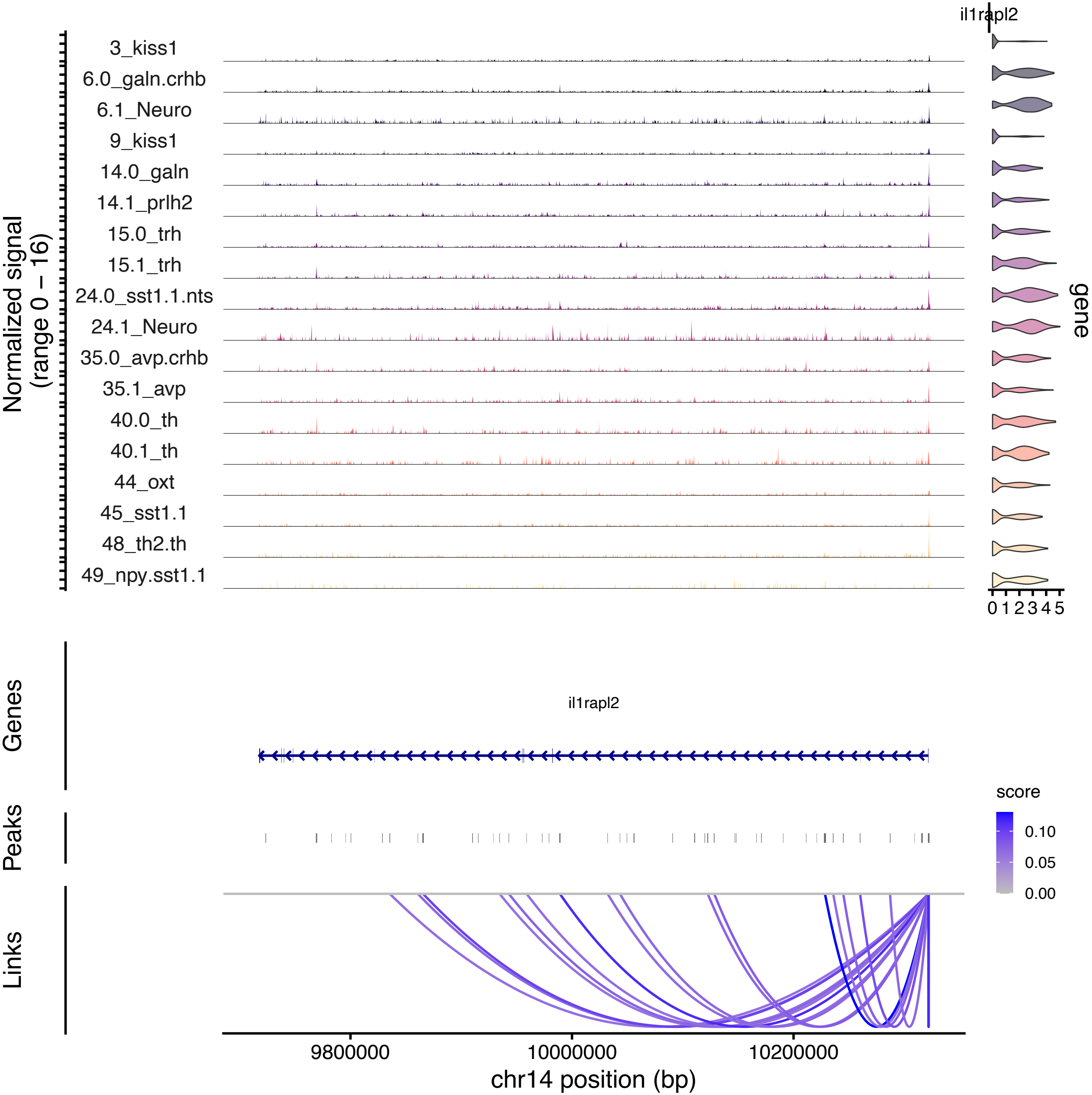

il1rapl2
Normalized signal
(range 0 – 16)
3_kiss1
6.0_galn.crhb
6.1_Neuro
9_kiss1
14.0_galn
14.1_prlh2
15.0_trh
15.1_trh
24.0_sst1.1.nts
24.1_Neuro
35.0_avp.crhb
35.1_avp
40.0_th
40.1_th
44_oxt
45_sst1.1
48_th2.th
49_npy.sst1.1
gene
0 1 2 3 4 5
Genes
il1rapl2
Peaks
score
0.10
0.05
0.00
Links
9800000
10000000
10200000
chr14 position (bp)

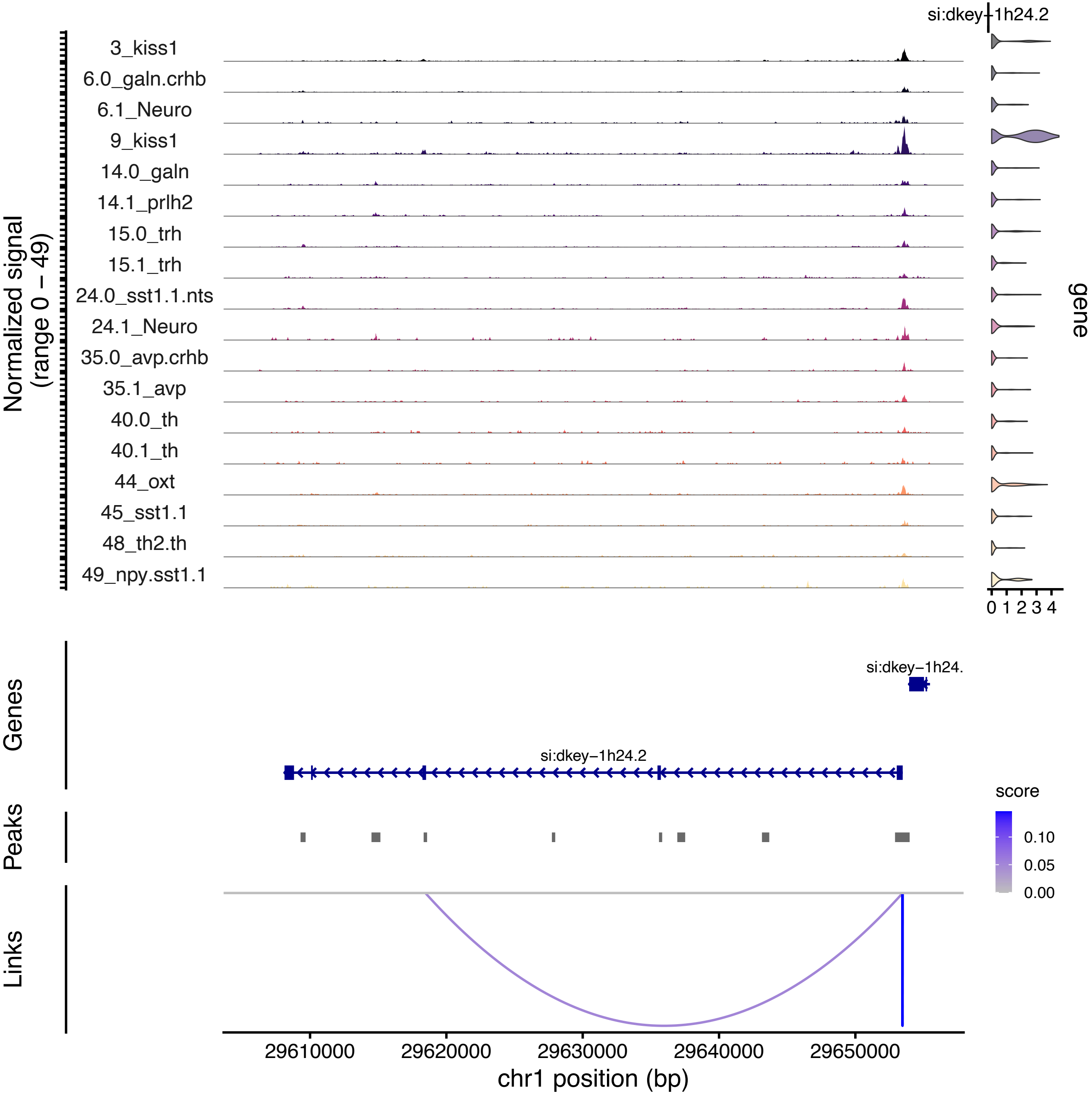

si:dkey–1h24.2
Normalized signal
(range 0 – 49)
3_kiss1
6.0_galn.crhb
6.1_Neuro
9_kiss1
14.0_galn
14.1_prlh2
15.0_trh
15.1_trh
24.0_sst1.1.nts
24.1_Neuro
35.0_avp.crhb
35.1_avp
40.0_th
40.1_th
44_oxt
45_sst1.1
48_th2.th
49_npy.sst1.1
gene
0 1 2 3 4
Genes
si:dkey–1h24.
si:dkey–1h24.2
Peaks
score
0.10
0.05
0.00
Links
29610000 29620000 29630000 29640000 29650000
chr1 position (bp)

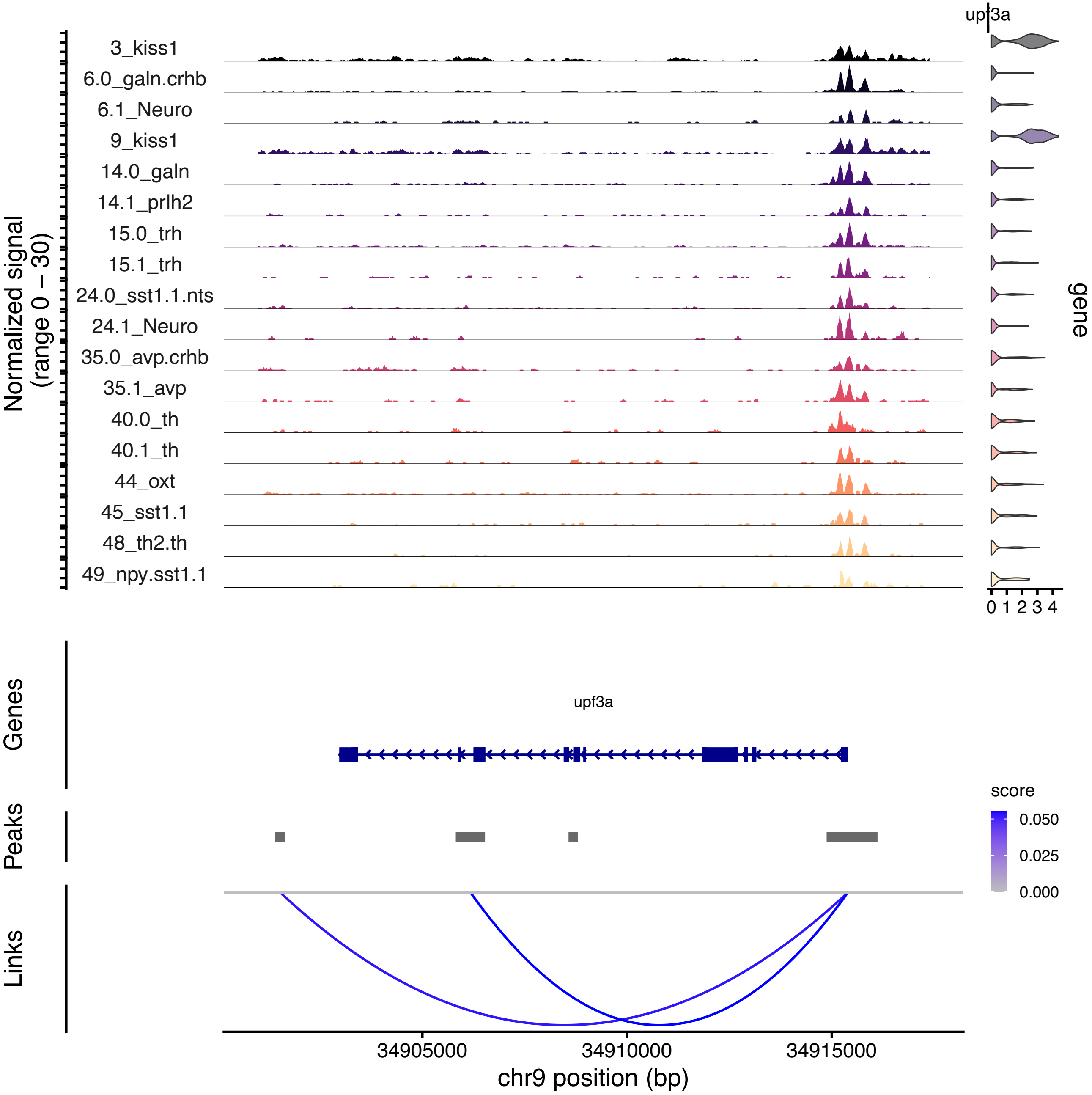

upf3a
Normalized signal
(range 0 – 30)
3_kiss1
6.0_galn.crhb
6.1_Neuro
9_kiss1
14.0_galn
14.1_prlh2
15.0_trh
15.1_trh
24.0_sst1.1.nts
24.1_Neuro
35.0_avp.crhb
35.1_avp
40.0_th
40.1_th
44_oxt
45_sst1.1
48_th2.th
49_npy.sst1.1
gene
0 1 2 3 4
Genes
upf3a
Peaks
score
0.050
0.025
0.000
Links
34905000
34910000
34915000
chr9 position (bp)

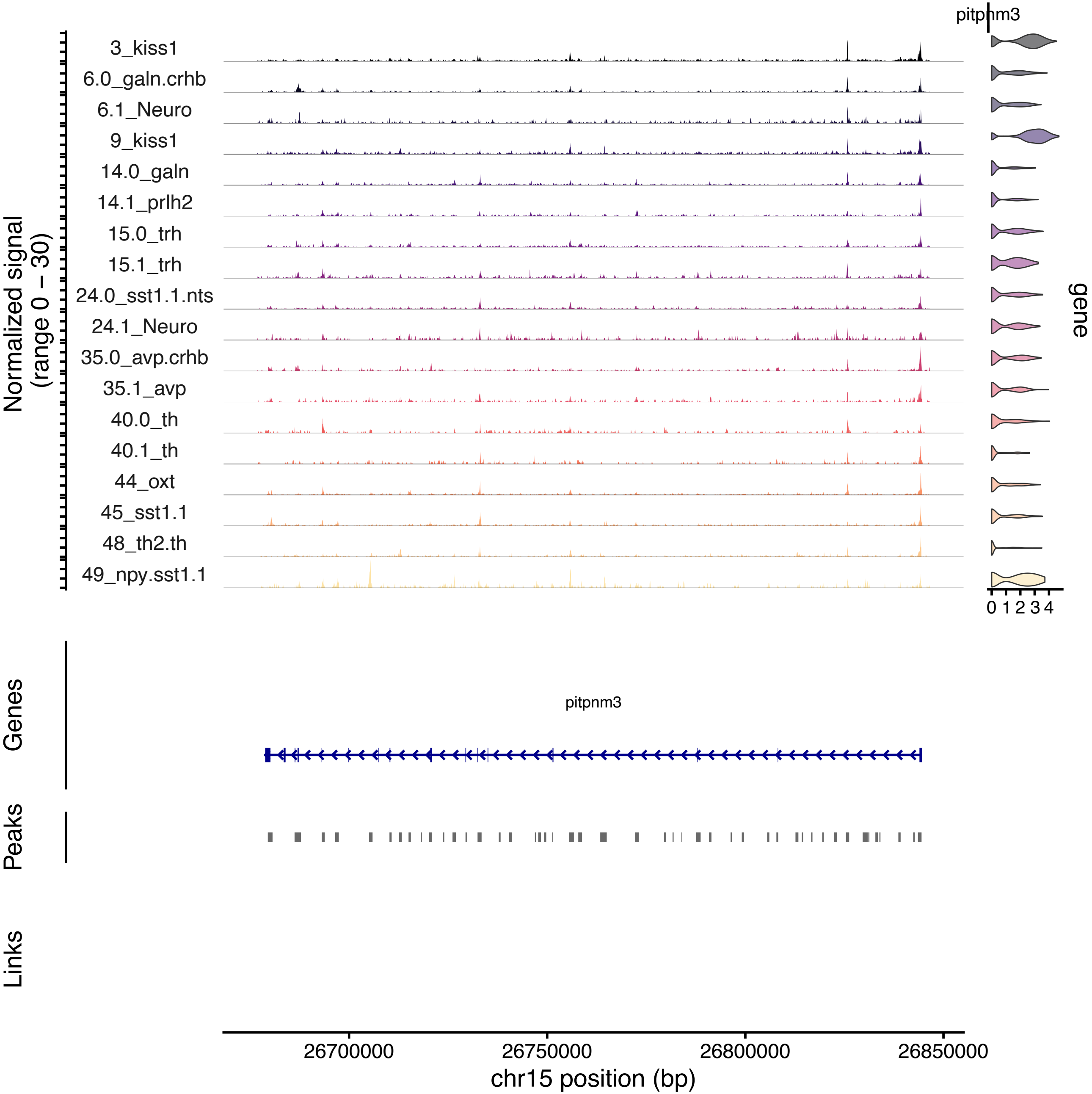

pitpnm3
Normalized signal
(range 0 – 30)
3_kiss1
6.0_galn.crhb
6.1_Neuro
9_kiss1
14.0_galn
14.1_prlh2
15.0_trh
15.1_trh
24.0_sst1.1.nts
24.1_Neuro
35.0_avp.crhb
35.1_avp
40.0_th
40.1_th
44_oxt
45_sst1.1
48_th2.th
49_npy.sst1.1
gene
0 1 2 3 4
Genes
pitpnm3
Peaks
Links
26700000 26750000 26800000 26850000
chr15 position (bp)

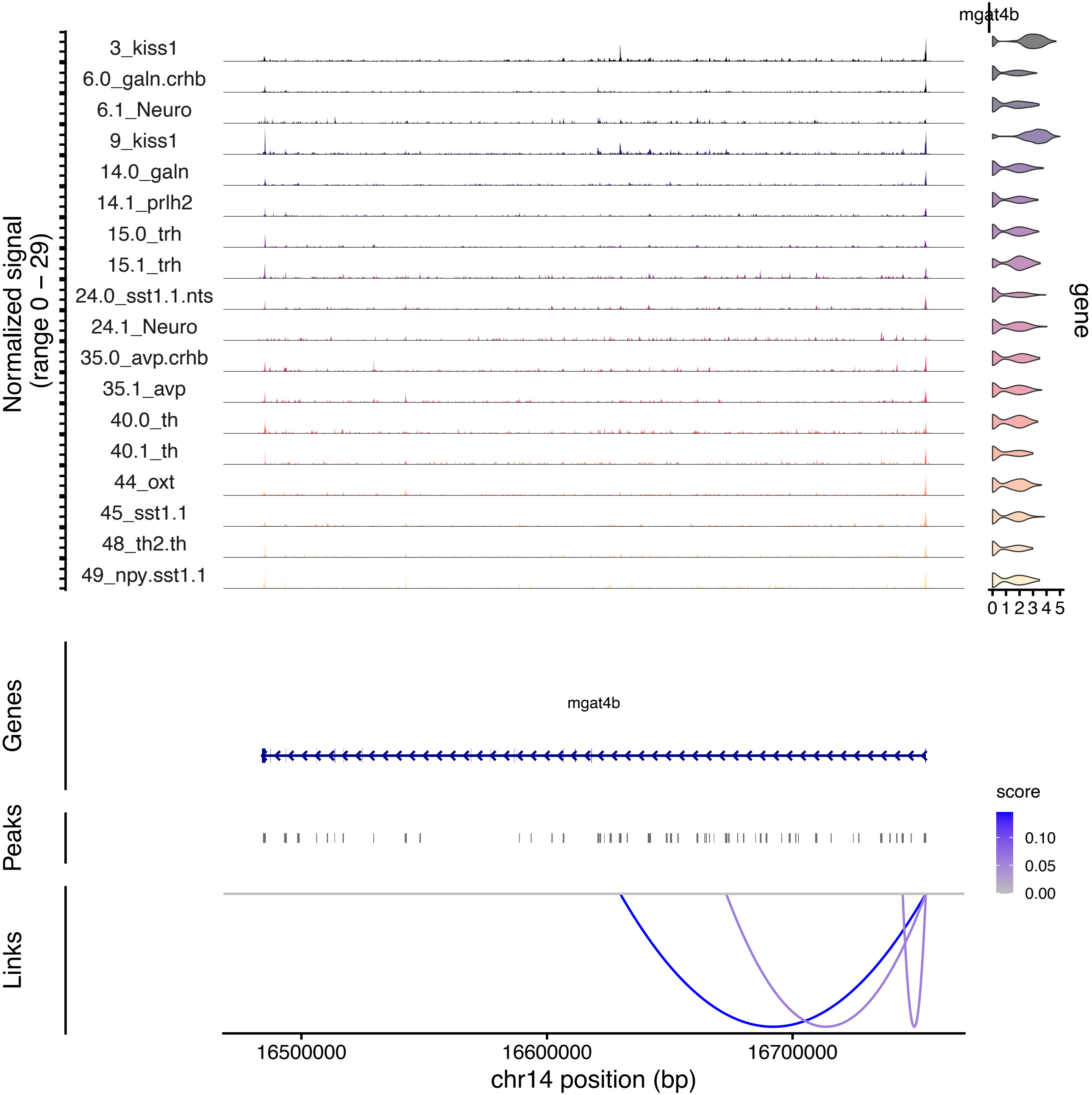

mgat4b
Normalized signal
(range 0 – 29)
3_kiss1
6.0_galn.crhb
6.1_Neuro
9_kiss1
14.0_galn
14.1_prlh2
15.0_trh
15.1_trh
24.0_sst1.1.nts
24.1_Neuro
35.0_avp.crhb
35.1_avp
40.0_th
40.1_th
44_oxt
45_sst1.1
48_th2.th
49_npy.sst1.1
gene
0 1 2 3 4 5
Genes
mgat4b
Peaks
score
0.10
0.05
0.00
Links
16500000
16600000
16700000
chr14 position (bp)

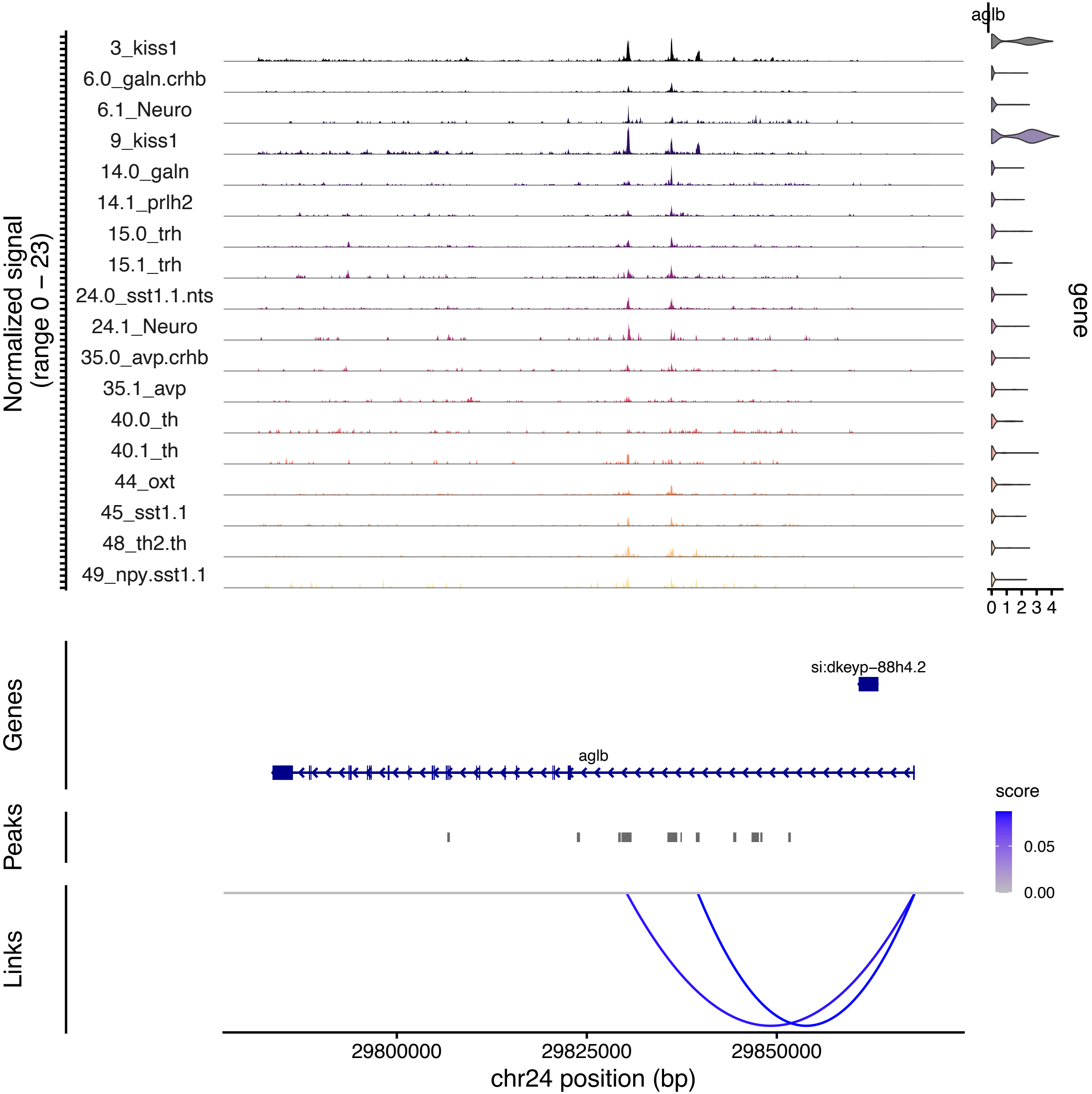

Normalized signal
(range 0 – 23)
3_kiss1
6.0_galn.crhb
6.1_Neuro
9_kiss1
14.0_galn
14.1_prlh2
15.0_trh
15.1_trh
24.0_sst1.1.nts
24.1_Neuro
35.0_avp.crhb
35.1_avp
40.0_th
40.1_th
44_oxt
45_sst1.1
48_th2.th
49_npy.sst1.1
aglb
gene
0 1 2 3 4
Genes
si:dkeyp–88h4.2
aglb
Peaks
Links
score
0.05
0.00
29800000
29825000
29850000
chr24 position (bp)

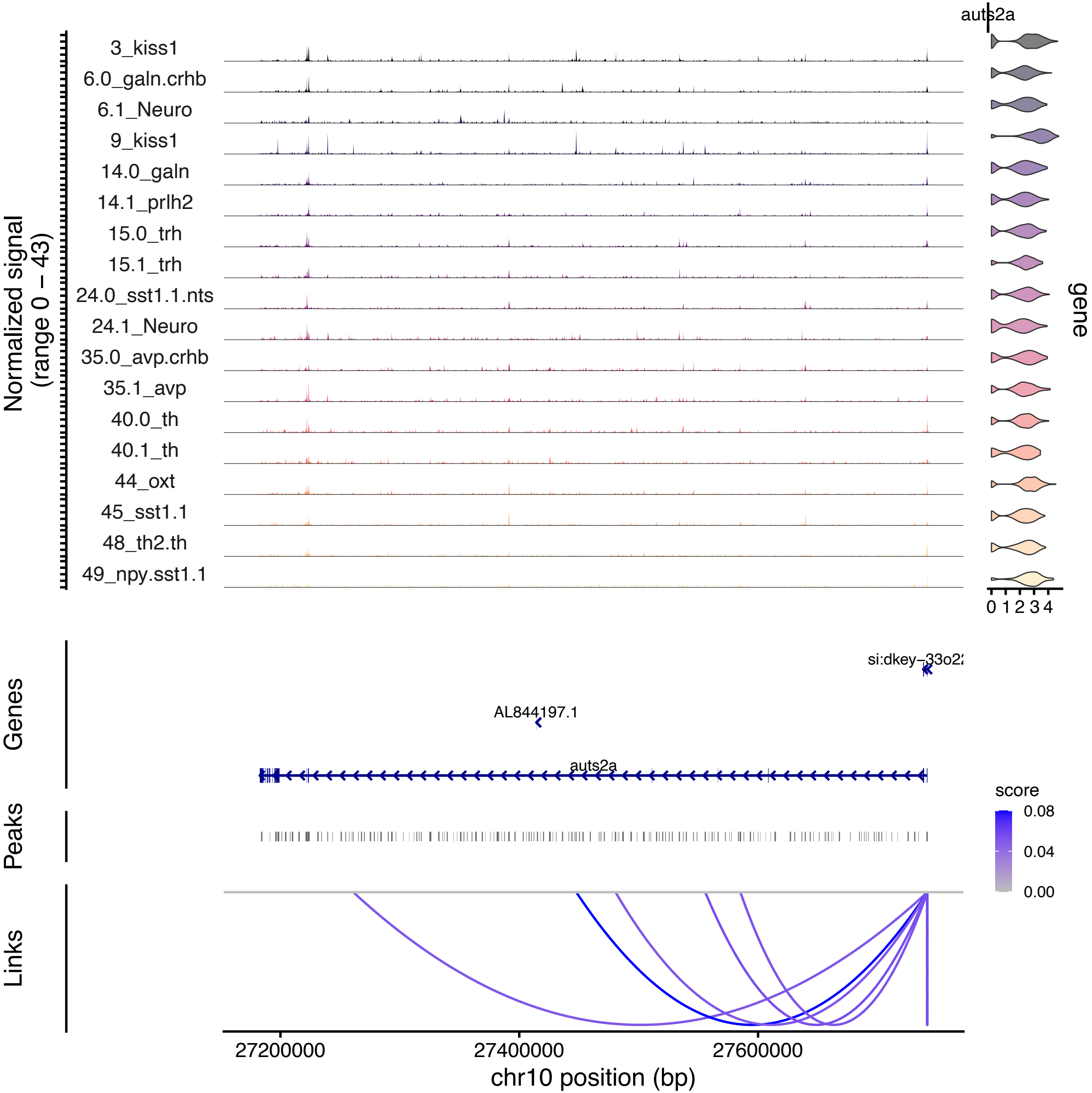

auts2a
Normalized signal
(range 0 – 43)
3_kiss1
6.0_galn.crhb
6.1_Neuro
9_kiss1
14.0_galn
14.1_prlh2
15.0_trh
15.1_trh
24.0_sst1.1.nts
24.1_Neuro
35.0_avp.crhb
35.1_avp
40.0_th
40.1_th
44_oxt
45_sst1.1
48_th2.th
49_npy.sst1.1
gene
0 1 2 3 4
Genes
si:dkey−33o22
AL844197.1
auts2a
Peaks
score
0.08
0.04
0.00
Links
27200000
27400000
27600000
chr10 position (bp)

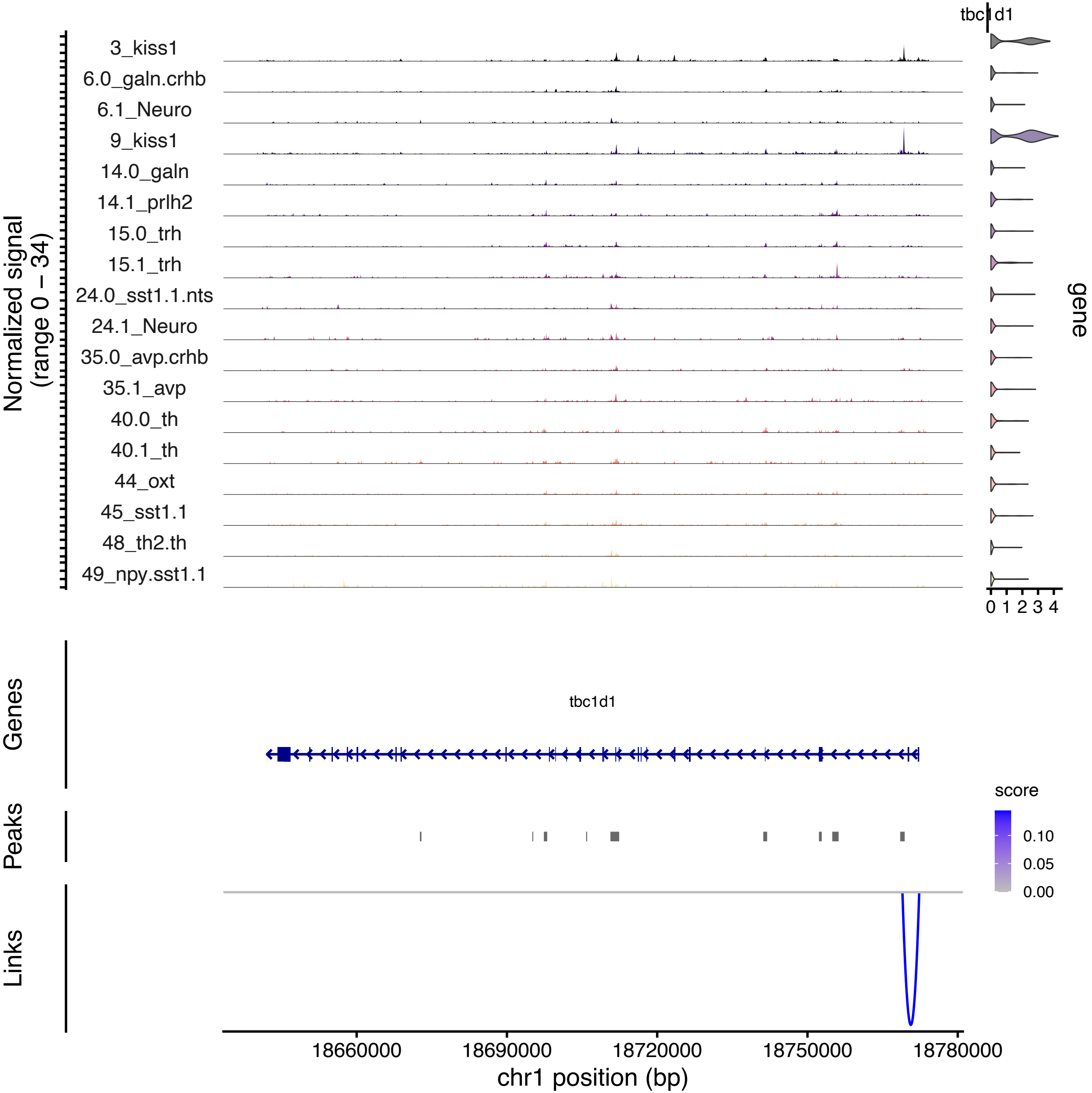

tbc1d1
Normalized signal
(range 0 – 34)
3_kiss1
6.0_galn.crhb
6.1_Neuro
9_kiss1
14.0_galn
14.1_prlh2
15.0_trh
15.1_trh
24.0_sst1.1.nts
24.1_Neuro
35.0_avp.crhb
35.1_avp
40.0_th
40.1_th
44_oxt
45_sst1.1
48_th2.th
49_npy.sst1.1
gene
0 1 2 3 4
Genes
tbc1d1
Peaks
score
0.10
0.05
0.00
Links
18660000
18690000
18720000
18750000
18780000
chr1 position (bp)

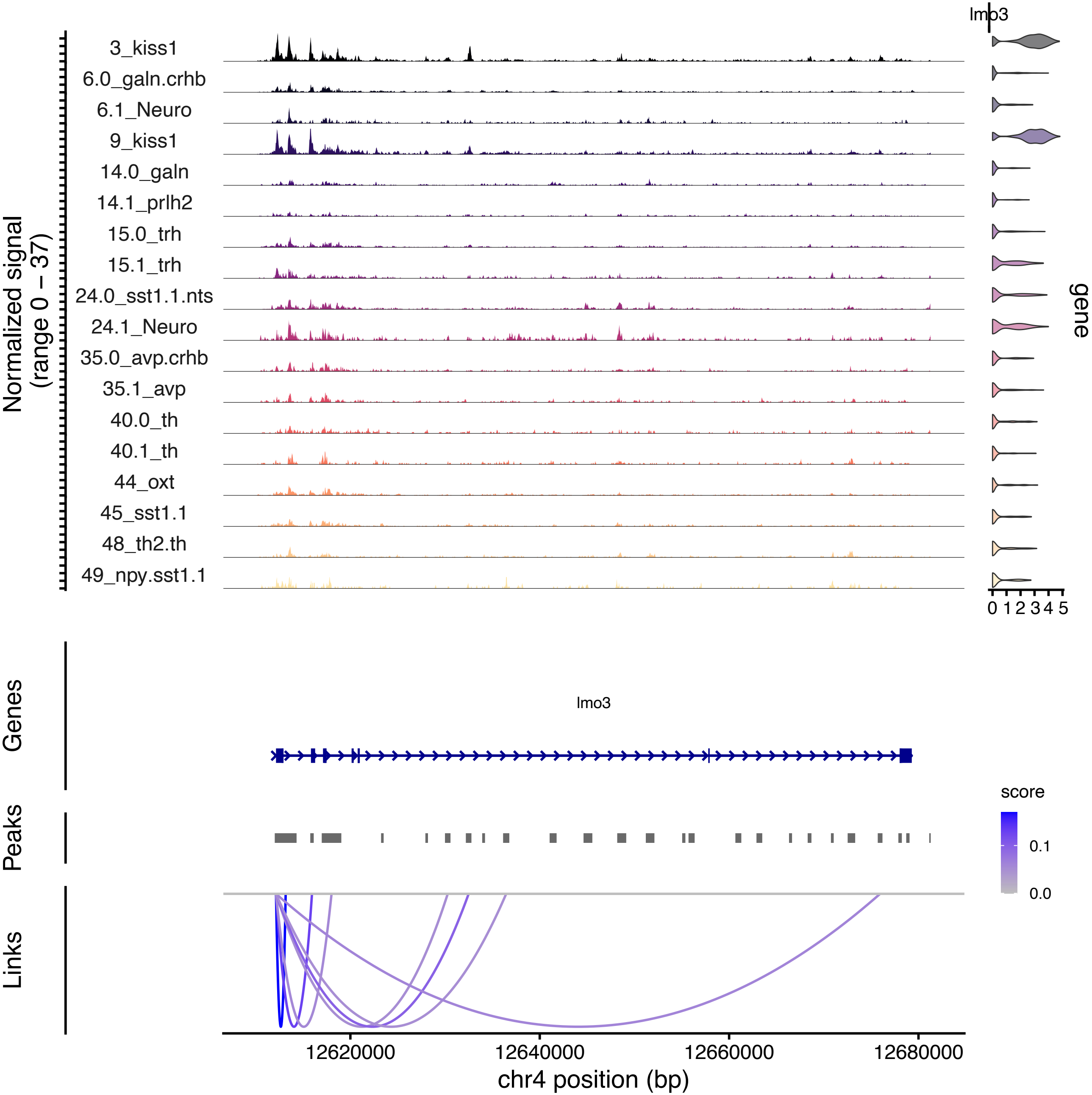

Normalized signal
(range 0 – 37)
3_kiss1
6.0_galn.crhb
6.1_Neuro
9_kiss1
14.0_galn
14.1_prlh2
15.0_trh
15.1_trh
24.0_sst1.1.nts
24.1_Neuro
35.0_avp.crhb
35.1_avp
40.0_th
40.1_th
44_oxt
45_sst1.1
48_th2.th
49_npy.sst1.1
lmo3
gene
0 1 2 3 4 5
Genes
lmo3
Peaks
Links
score
0.1
0.0
12620000
12640000
12660000
12680000
chr4 position (bp)

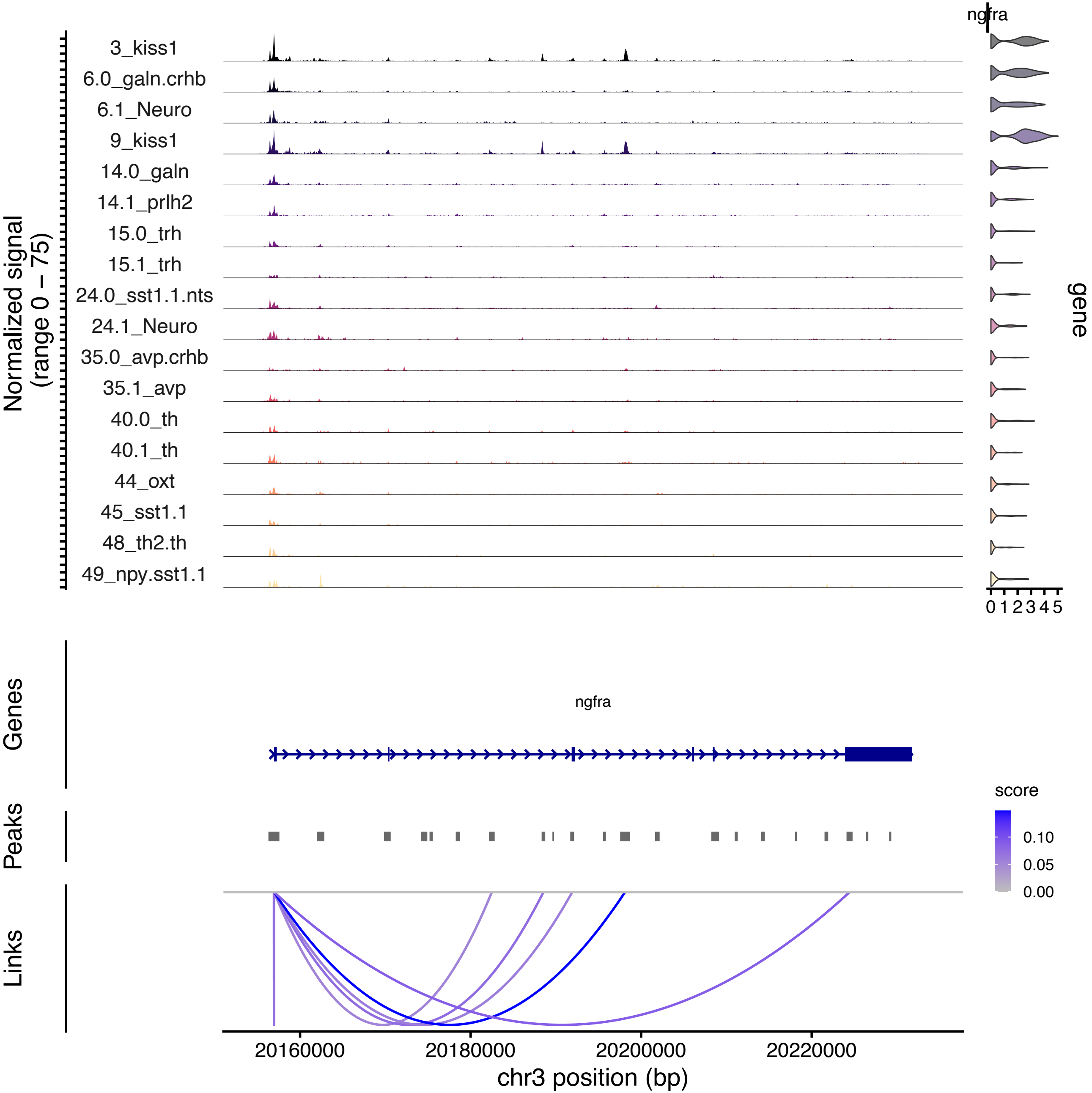

Normalized signal
(range 0 – 75)
3_kiss1
6.0_galn.crhb
6.1_Neuro
9_kiss1
14.0_galn
14.1_prlh2
15.0_trh
15.1_trh
24.0_sst1.1.nts
24.1_Neuro
35.0_avp.crhb
35.1_avp
40.0_th
40.1_th
44_oxt
45_sst1.1
48_th2.th
49_npy.sst1.1
ngfra
gene
0 1 2 3 4 5
Genes
ngfra
Peaks
Links
score
0.10
0.05
0.00
20160000 20180000 20200000 20220000
chr3 position (bp)

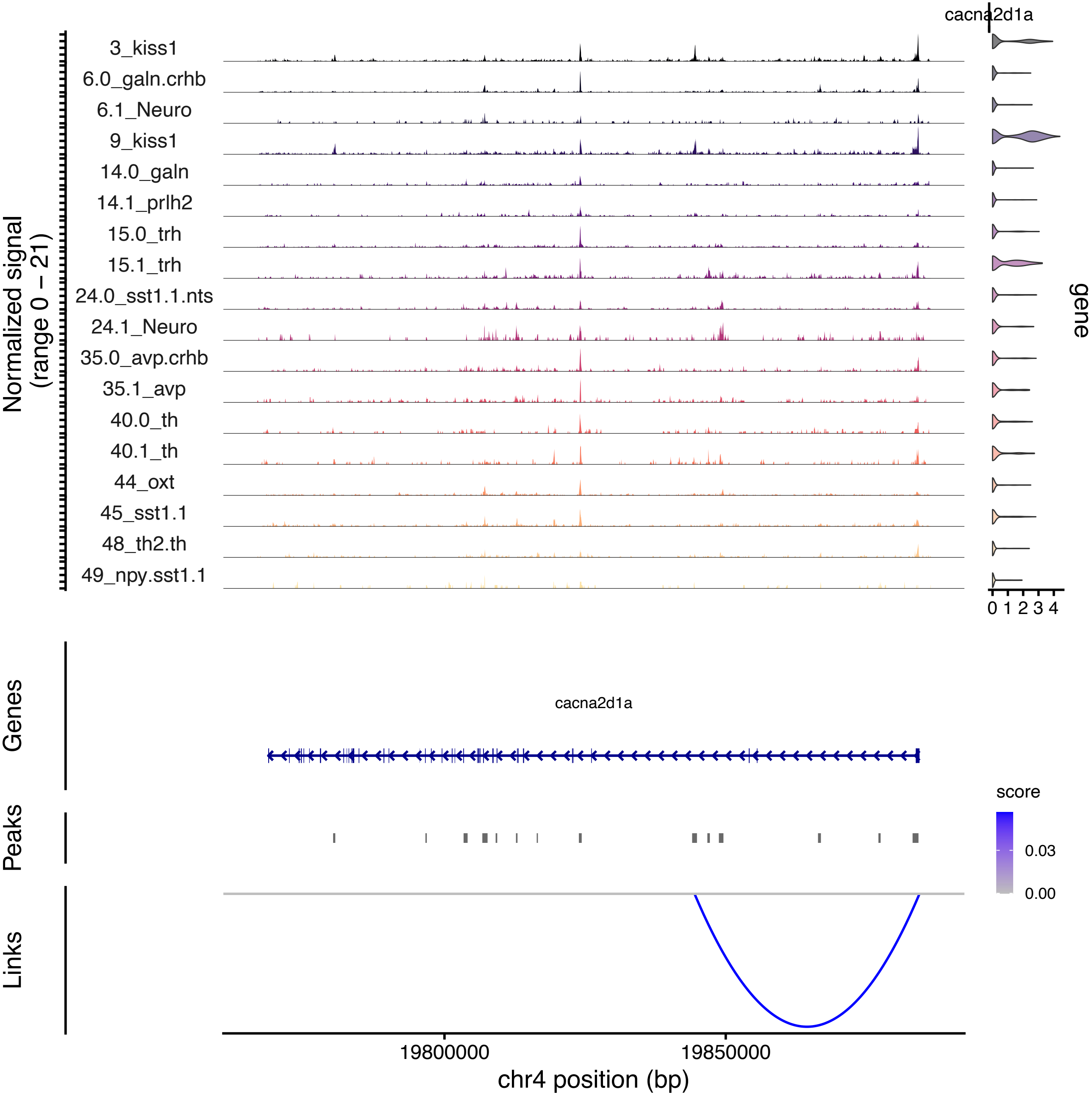

cacna2d1a
Normalized signal
(range 0 – 21)
3_kiss1
6.0_galn.crhb
6.1_Neuro
9_kiss1
14.0_galn
14.1_prlh2
15.0_trh
15.1_trh
24.0_sst1.1.nts
24.1_Neuro
35.0_avp.crhb
35.1_avp
40.0_th
40.1_th
44_oxt
45_sst1.1
48_th2.th
49_npy.sst1.1
gene
0 1 2 3 4
Genes
cacna2d1a
Peaks
Links
score
0.03
0.00
19800000
19850000
chr4 position (bp)

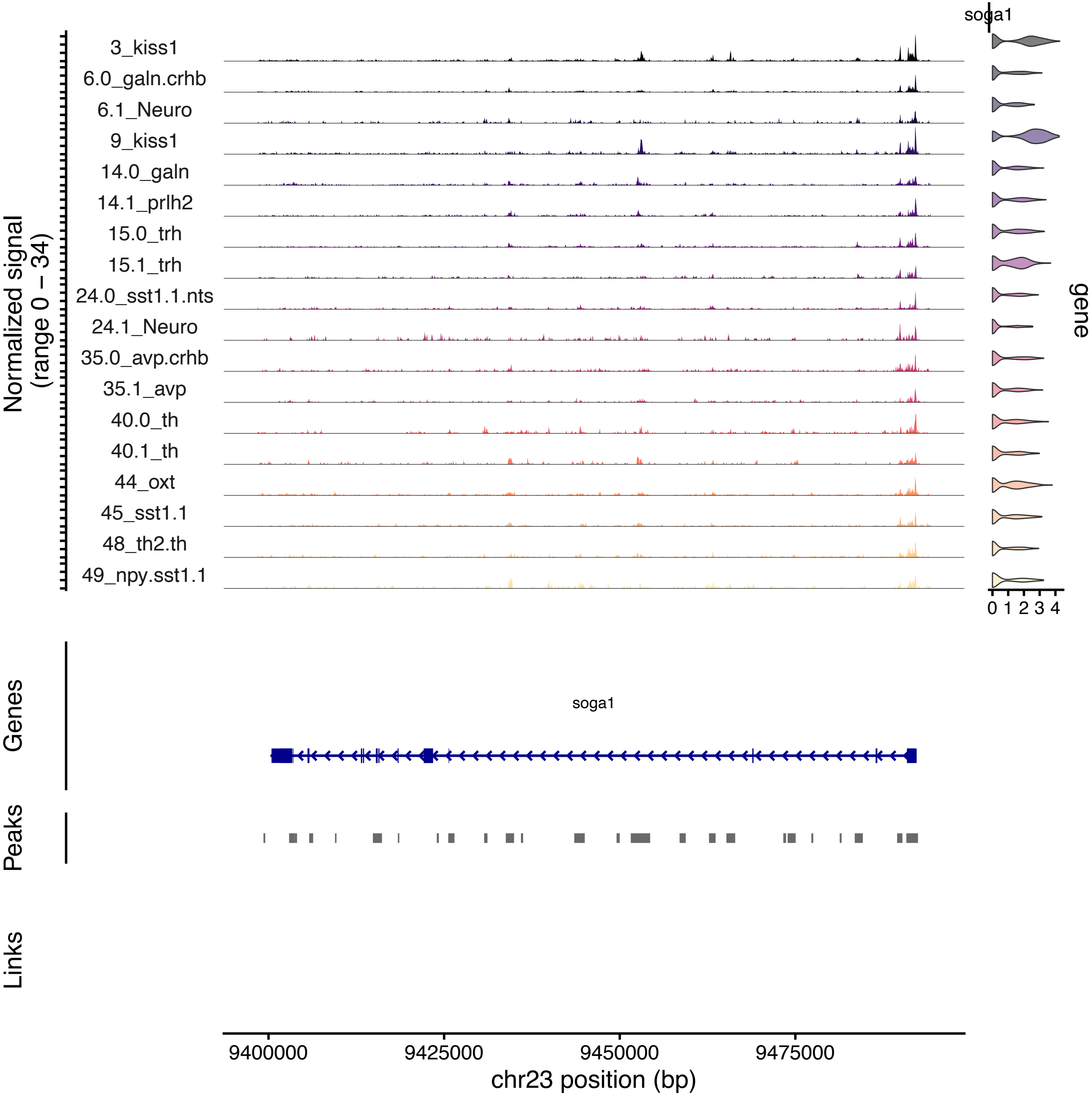

soga1
Normalized signal (range 0 – 34)
3_kiss1
6.0_galn.crhb
6.1_Neuro
9_kiss1
14.0_galn
14.1_prlh2
15.0_trh
15.1_trh
24.0_sst1.1.nts
24.1_Neuro
35.0_avp.crhb
35.1_avp
40.0_th
40.1_th
44_oxt
45_sst1.1
48_th2.th
49_npy.sst1.1
gene
0 1 2 3 4
Genes
soga1
Peaks
Links
9400000 9425000 9450000 9475000
chr23 position (bp)

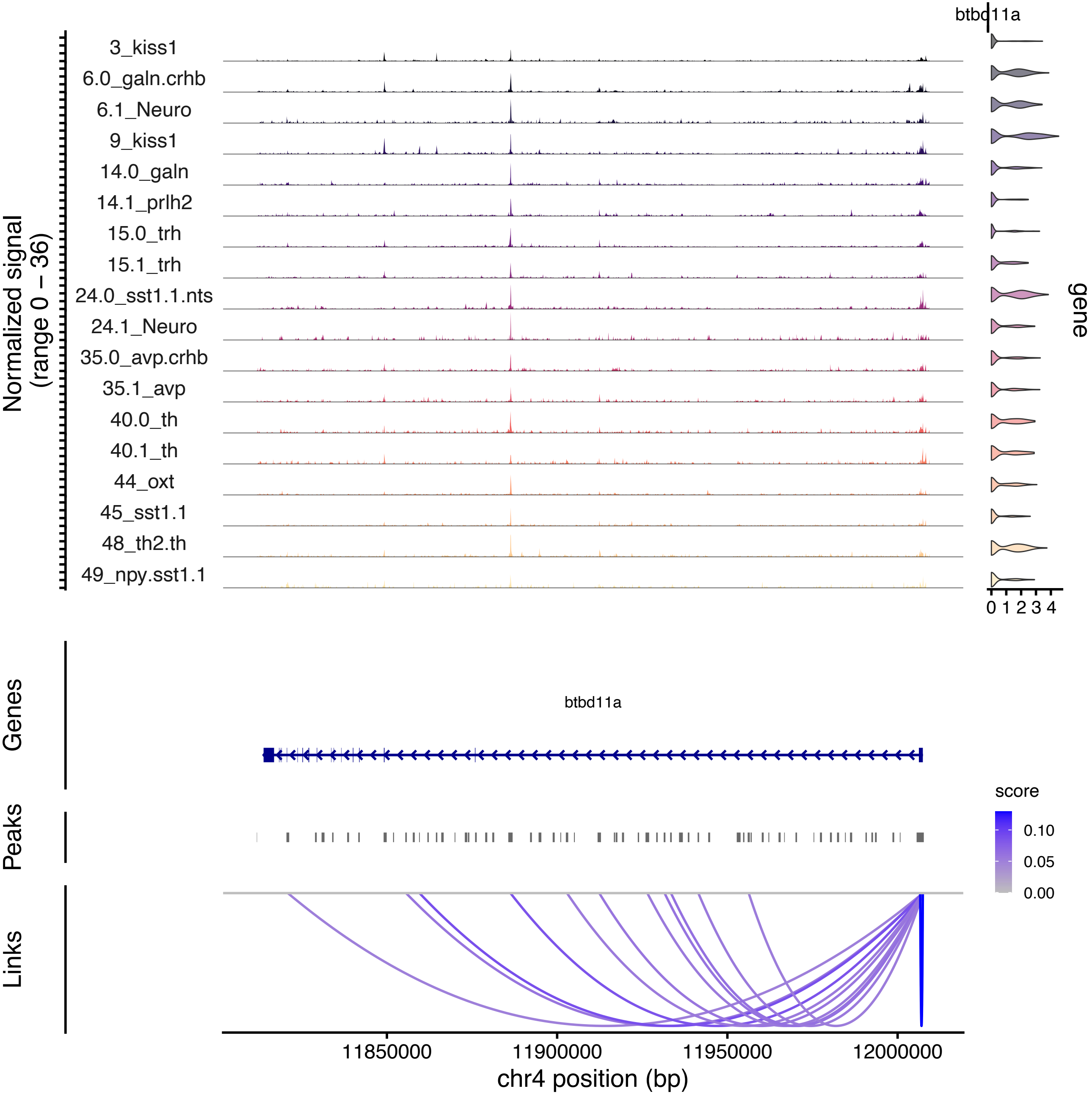

btbd11a
Normalized signal
(range 0 – 36)
3_kiss1
6.0_galn.crhb
6.1_Neuro
9_kiss1
14.0_galn
14.1_prlh2
15.0_trh
15.1_trh
24.0_sst1.1.nts
24.1_Neuro
35.0_avp.crhb
35.1_avp
40.0_th
40.1_th
44_oxt
45_sst1.1
48_th2.th
49_npy.sst1.1
gene
0 1 2 3 4
Genes
btbd11a
Peaks
score
0.10
0.05
0.00
Links
11850000
11900000
11950000
12000000
chr4 position (bp)

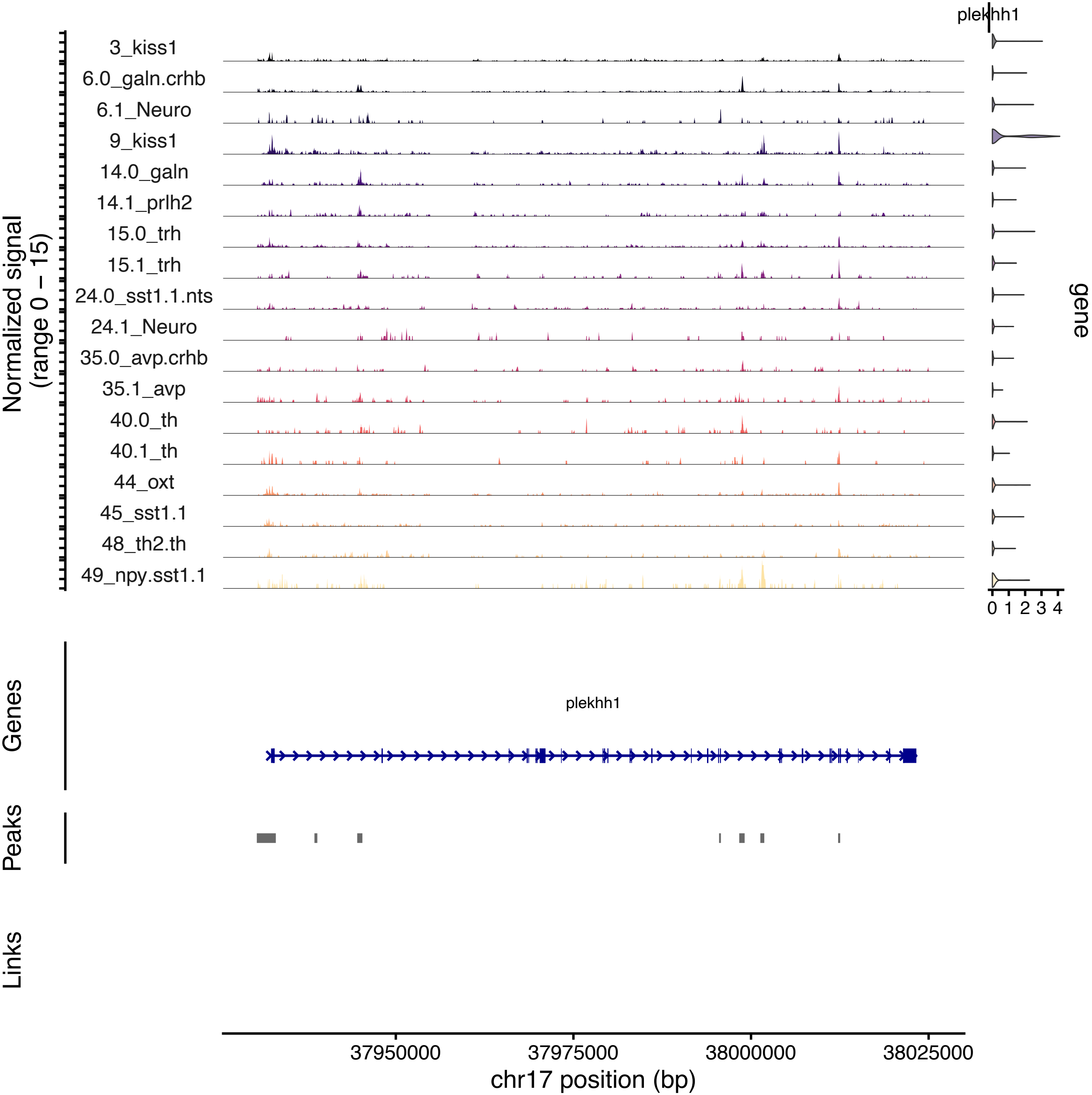

plekhh1
Normalized signal
(range 0 – 15)
3_kiss1
6.0_galn.crhb
6.1_Neuro
9_kiss1
14.0_galn
14.1_prlh2
15.0_trh
15.1_trh
24.0_sst1.1.nts
24.1_Neuro
35.0_avp.crhb
35.1_avp
40.0_th
40.1_th
44_oxt
45_sst1.1
48_th2.th
49_npy.sst1.1
gene
0 1 2 3 4
Genes
plekhh1
Peaks
Links
37950000 37975000 38000000 38025000
chr17 position (bp)

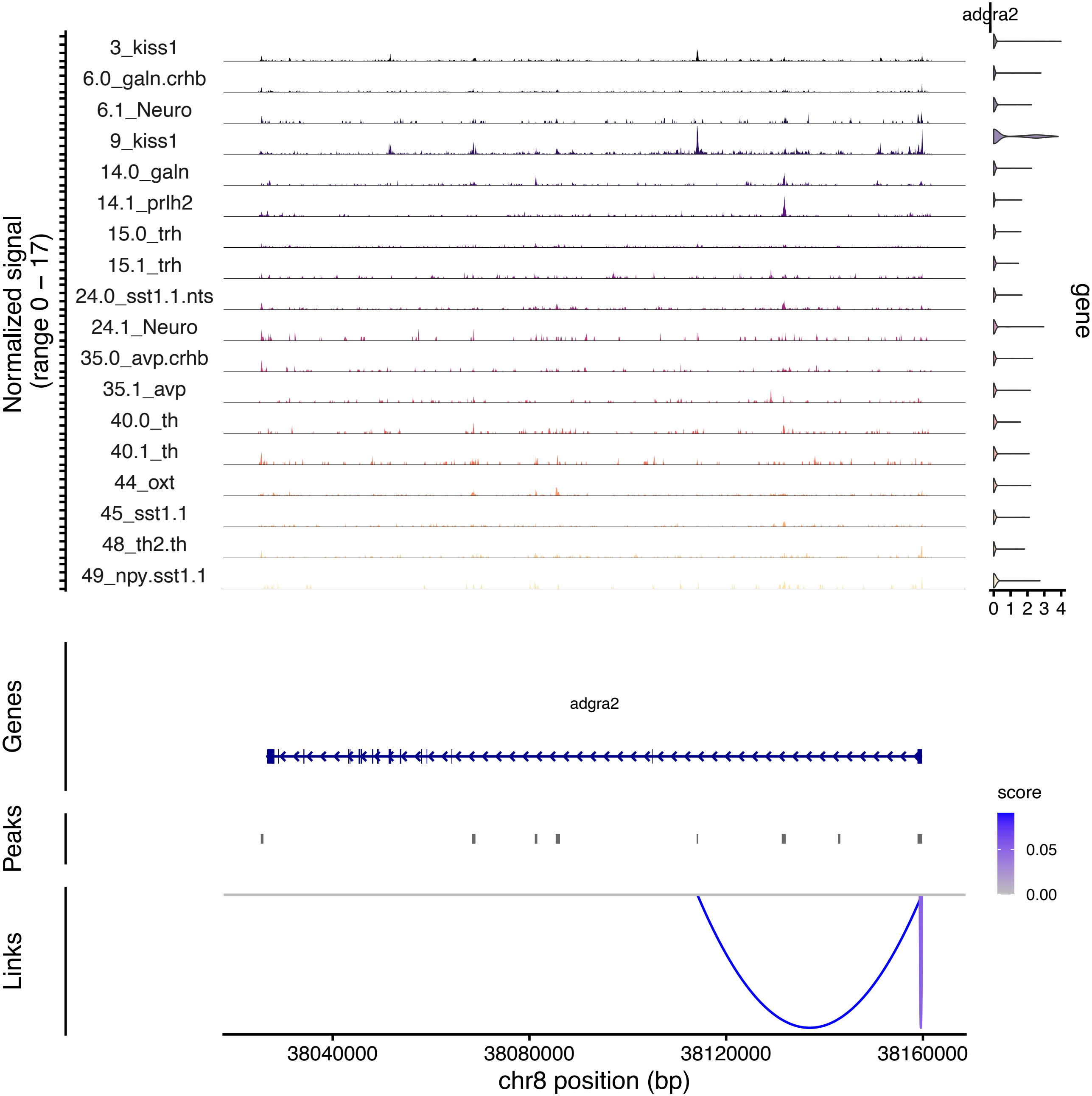

adgra2
Normalized signal
(range 0 – 17)
3_kiss1
6.0_galn.crhb
6.1_Neuro
9_kiss1
14.0_galn
14.1_prlh2
15.0_trh
15.1_trh
24.0_sst1.1.nts
24.1_Neuro
35.0_avp.crhb
35.1_avp
40.0_th
40.1_th
44_oxt
45_sst1.1
48_th2.th
49_npy.sst1.1
gene
0 1 2 3 4
Genes
adgra2
Peaks
score
0.05
0.00
Links
38040000
38080000
38120000
38160000
chr8 position (bp)

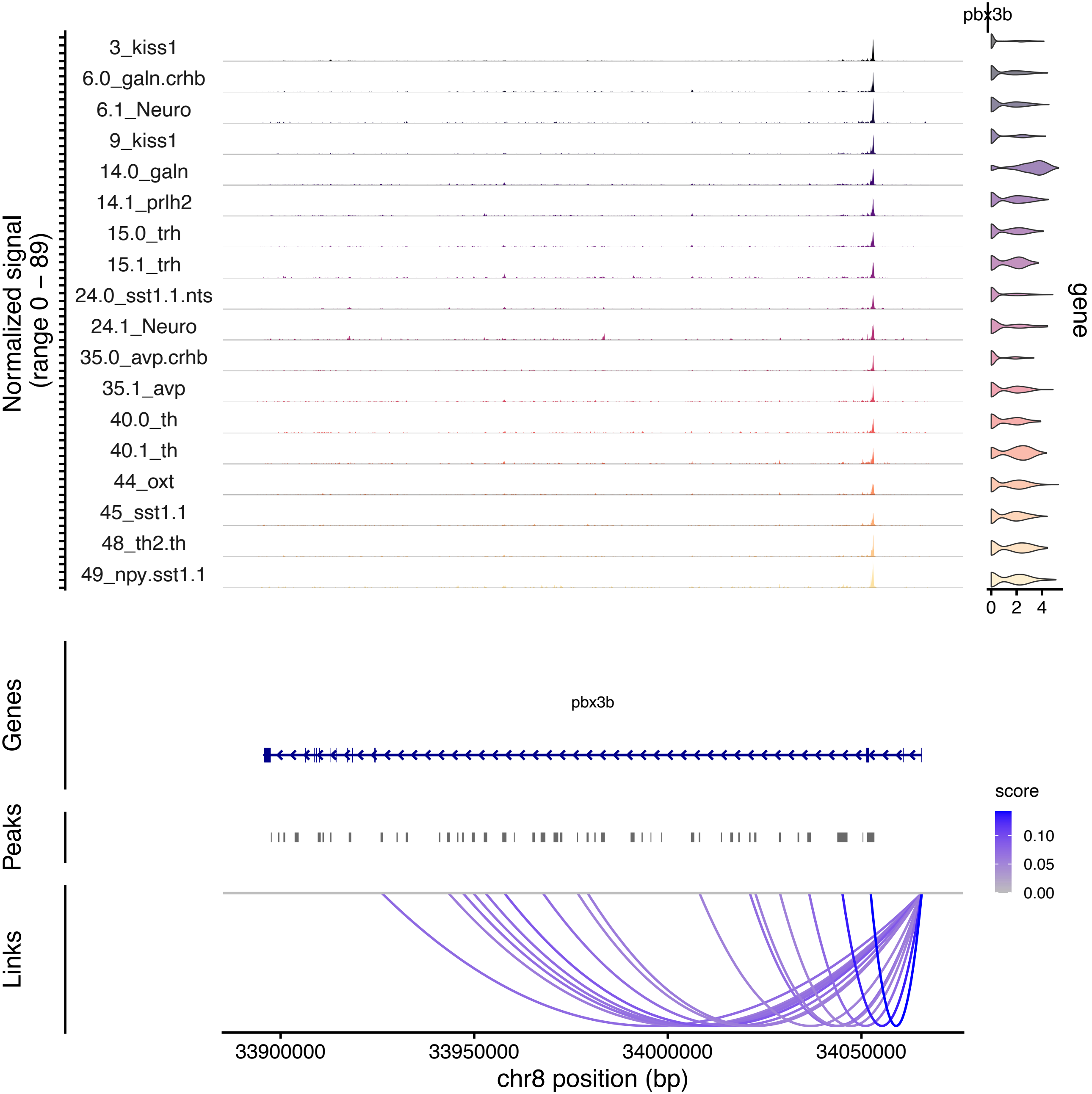

Normalized signal
(range 0 – 89)
3_kiss1
6.0_galn.crhb
6.1_Neuro
9_kiss1
14.0_galn
14.1_prlh2
15.0_trh
15.1_trh
24.0_sst1.1.nts
24.1_Neuro
35.0_avp.crhb
35.1_avp
40.0_th
40.1_th
44_oxt
45_sst1.1
48_th2.th
49_npy.sst1.1
pbx3b
gene
0 2 4
Genes
pbx3b
Peaks
Links
score
0.10
0.05
0.00
33900000 33950000 34000000 34050000
chr8 position (bp)

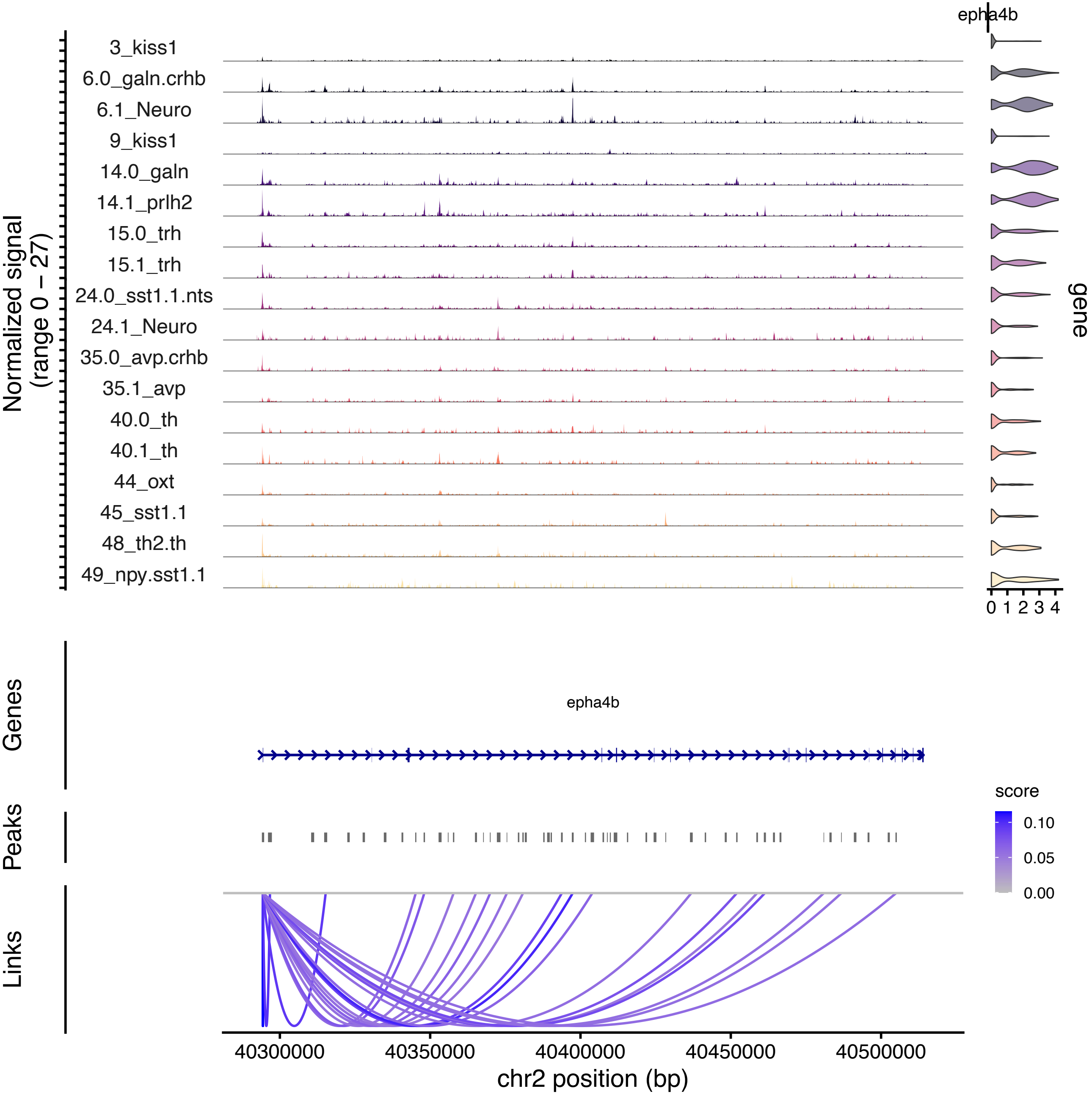

epha4b
Normalized signal
(range 0 – 27)
3_kiss1
6.0_galn.crhb
6.1_Neuro
9_kiss1
14.0_galn
14.1_prlh2
15.0_trh
15.1_trh
24.0_sst1.1.nts
24.1_Neuro
35.0_avp.crhb
35.1_avp
40.0_th
40.1_th
44_oxt
45_sst1.1
48_th2.th
49_npy.sst1.1
gene
0 1 2 3 4
Genes
epha4b
Peaks
score
0.10
0.05
0.00
Links
40300000
40350000
40400000
40450000
40500000
chr2 position (bp)

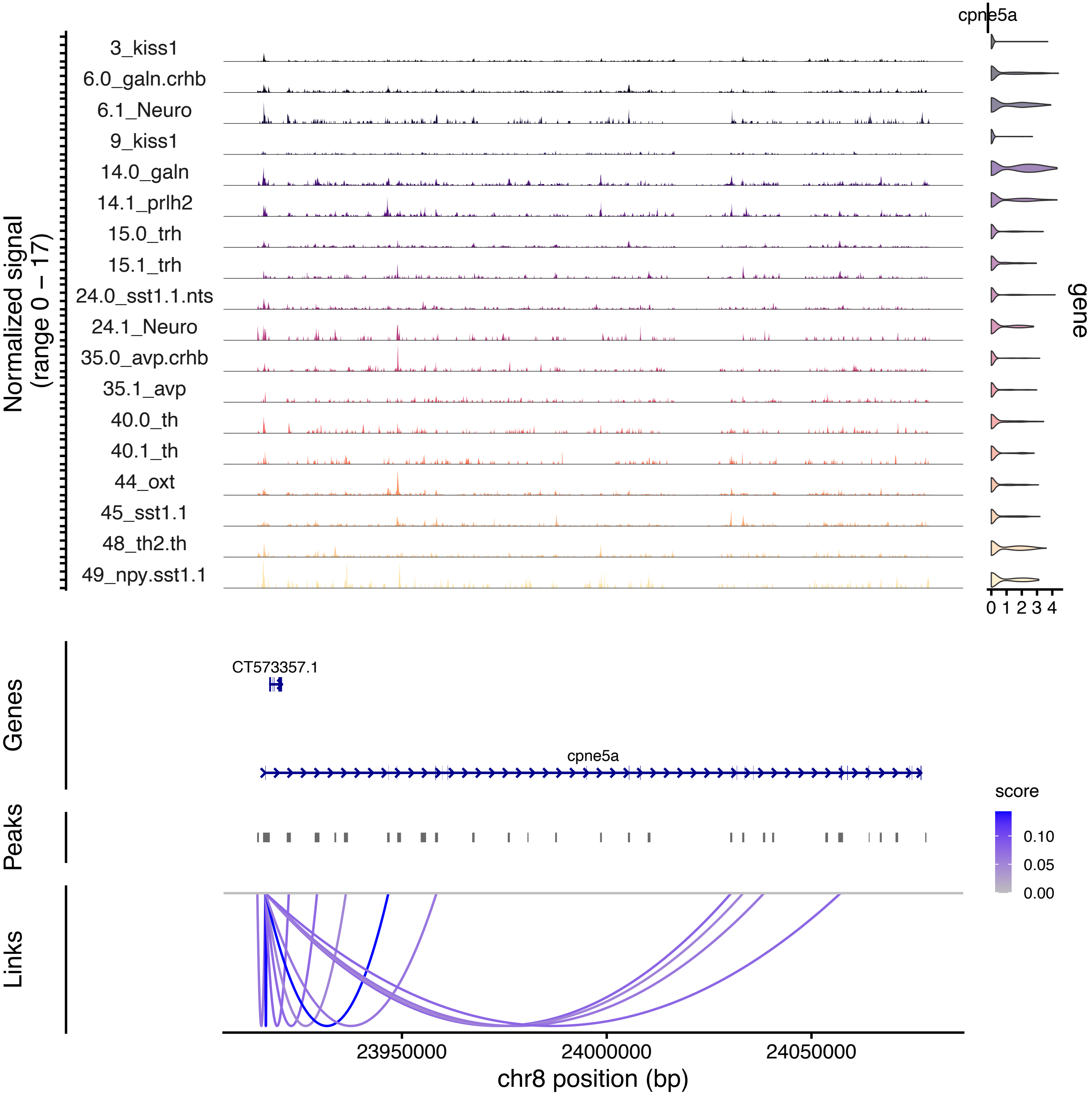

cpne5a
Normalized signal
(range 0 – 17)
3_kiss1
6.0_galn.crhb
6.1_Neuro
9_kiss1
14.0_galn
14.1_prlh2
15.0_trh
15.1_trh
24.0_sst1.1.nts
24.1_Neuro
35.0_avp.crhb
35.1_avp
40.0_th
40.1_th
44_oxt
45_sst1.1
48_th2.th
49_npy.sst1.1
gene
0 1 2 3 4
Genes
CT573357.1
cpne5a
Peaks
score
0.10
0.05
0.00
Links
23950000
24000000
24050000
chr8 position (bp)

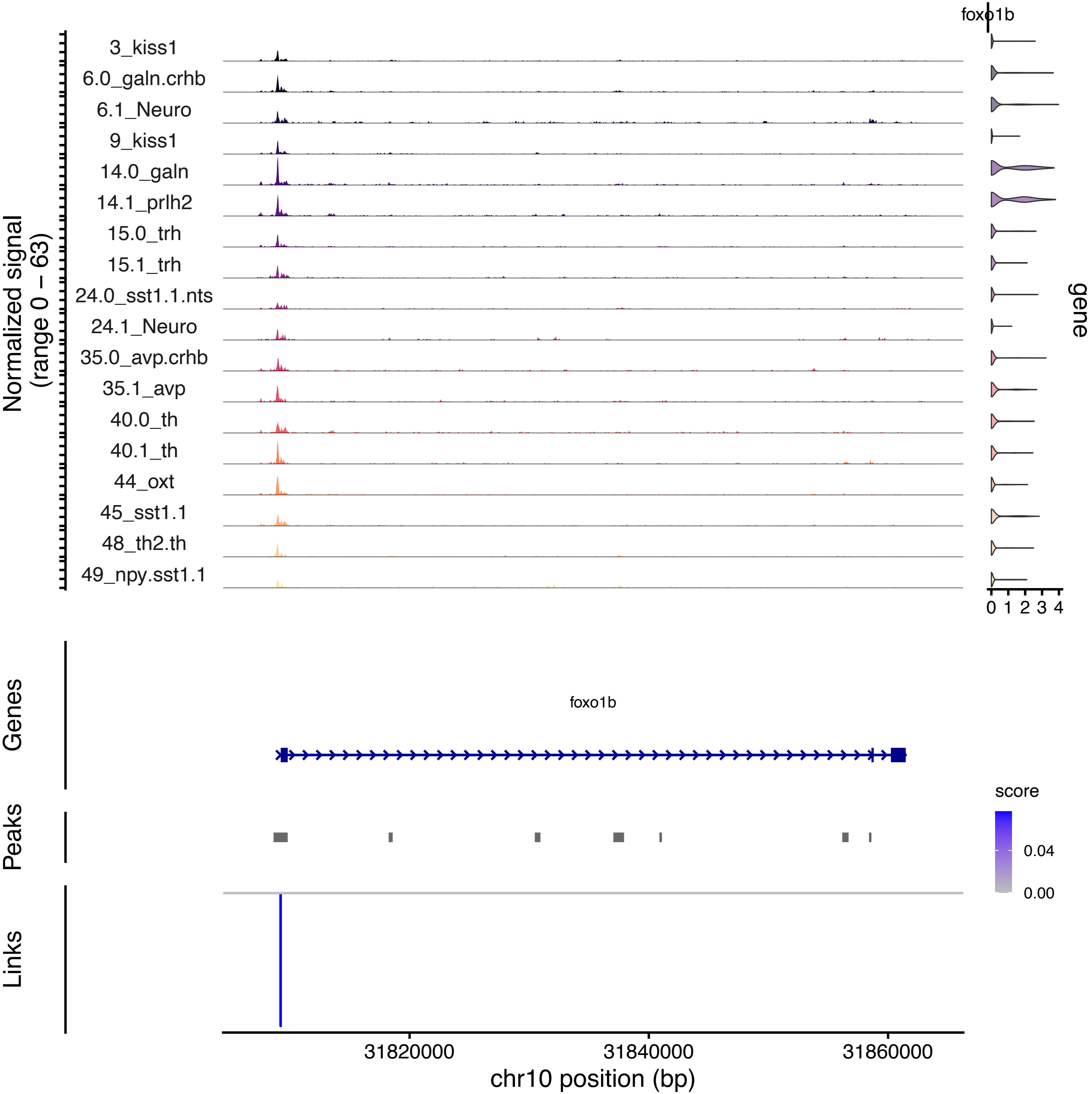

Normalized signal
(range 0 – 63)
3_kiss1
6.0_galn.crhb
6.1_Neuro
9_kiss1
14.0_galn
14.1_prlh2
15.0_trh
15.1_trh
24.0_sst1.1.nts
24.1_Neuro
35.0_avp.crhb
35.1_avp
40.0_th
40.1_th
44_oxt
45_sst1.1
48_th2.th
49_npy.sst1.1
foxo1b
gene
0 1 2 3 4
Genes
foxo1b
Peaks
score
0.04
0.00
Links
31820000
31840000
31860000
chr10 position (bp)

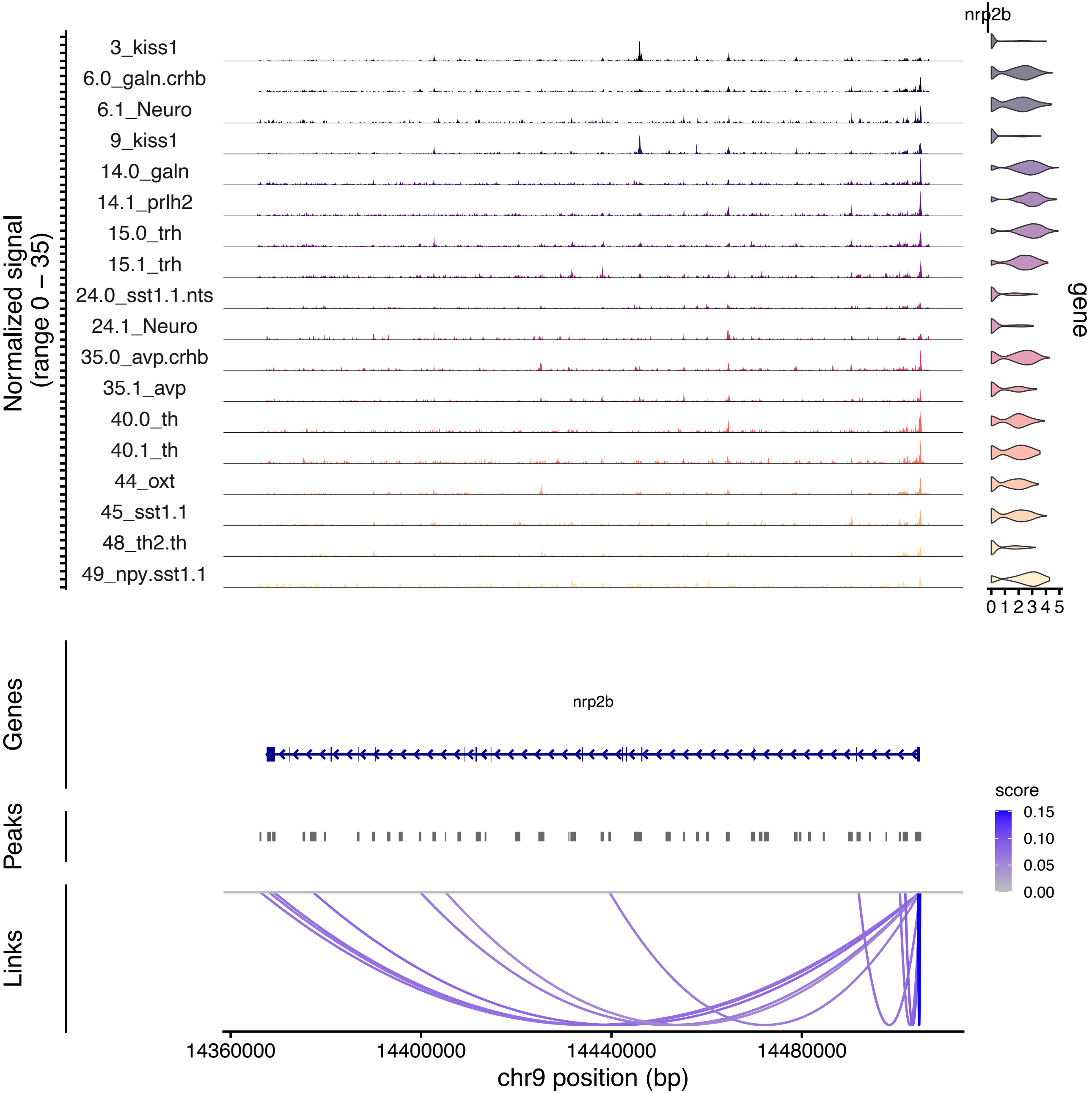

nrp2b
Normalized signal
(range 0 – 35)
3_kiss1
6.0_galn.crhb
6.1_Neuro
9_kiss1
14.0_galn
14.1_prlh2
15.0_trh
15.1_trh
24.0_sst1.1.nts
24.1_Neuro
35.0_avp.crhb
35.1_avp
40.0_th
40.1_th
44_oxt
45_sst1.1
48_th2.th
49_npy.sst1.1
gene
0 1 2 3 4 5
Genes
nrp2b
Peaks
score
0.15
0.10
0.05
0.00
Links
14360000
14400000
14440000
14480000
chr9 position (bp)

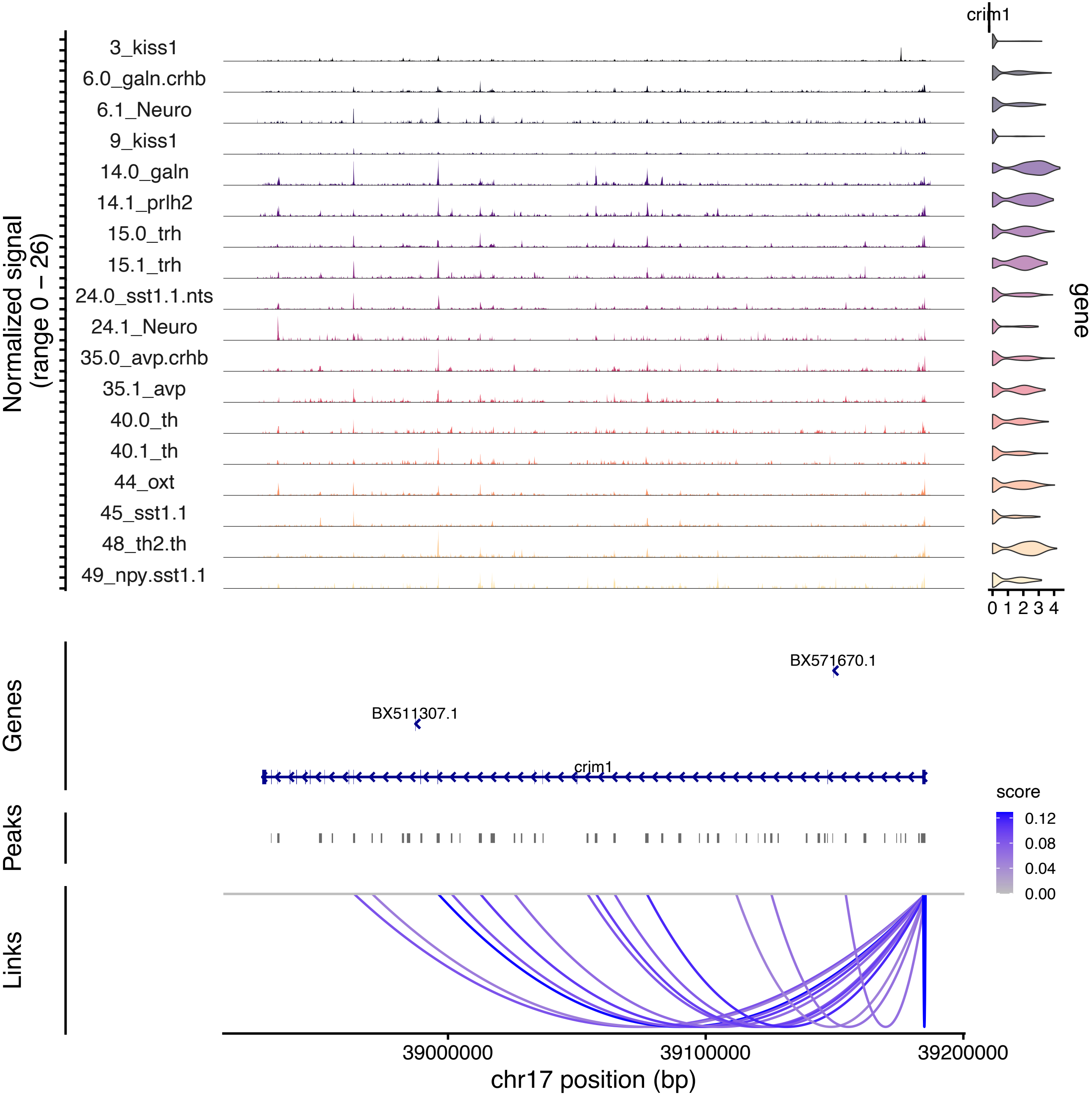

crim1
Normalized signal
(range 0 – 26)
3_kiss1
6.0_galn.crhb
6.1_Neuro
9_kiss1
14.0_galn
14.1_prlh2
15.0_trh
15.1_trh
24.0_sst1.1.nts
24.1_Neuro
35.0_avp.crhb
35.1_avp
40.0_th
40.1_th
44_oxt
45_sst1.1
48_th2.th
49_npy.sst1.1
gene
0 1 2 3 4
Genes
BX571670.1
BX511307.1
crim1
Peaks
score
0.12
0.08
0.04
0.00
Links
39000000
39100000
39200000
chr17 position (bp)

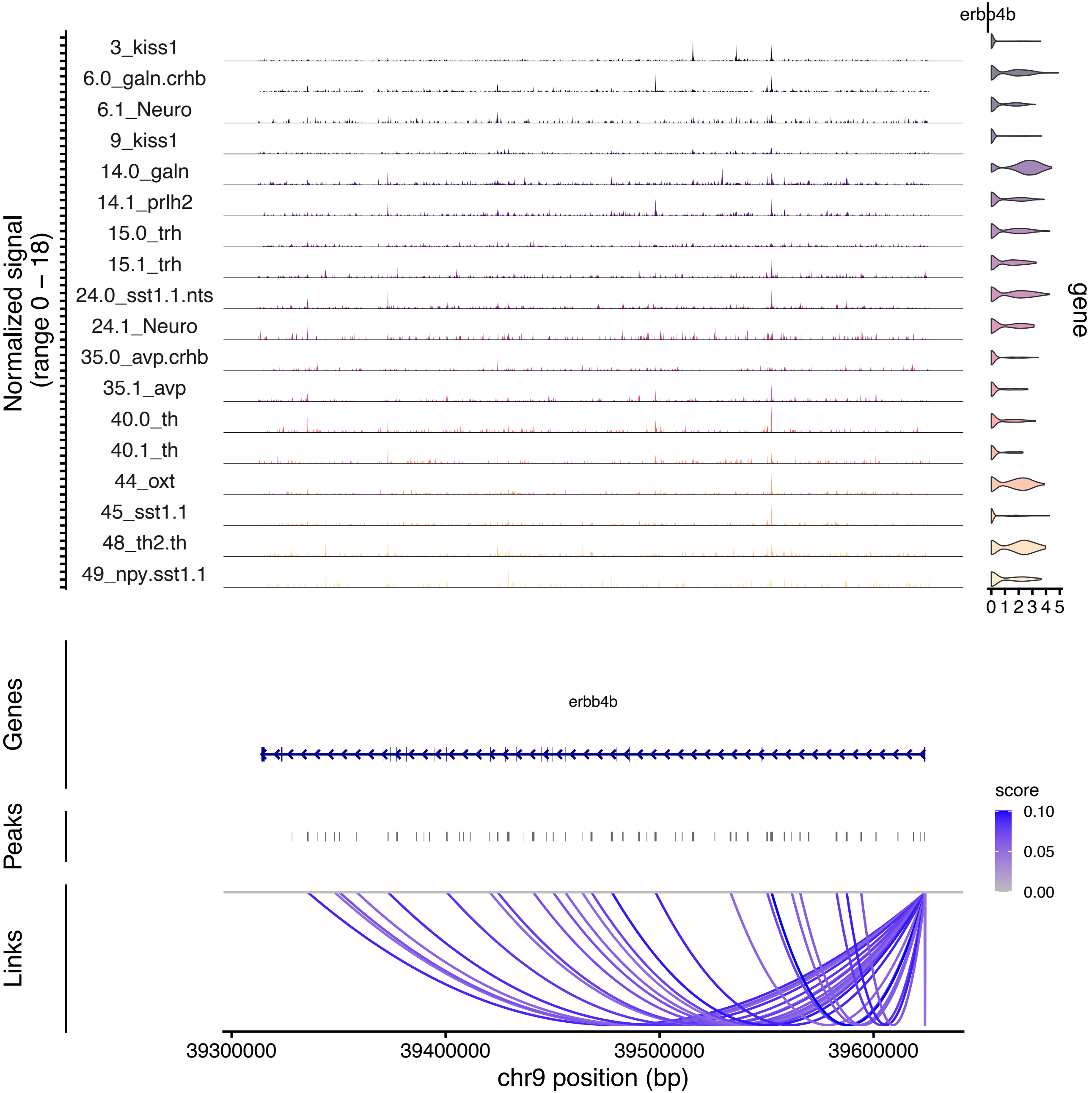

Normalized signal
(range 0 – 18)
3_kiss1
6.0_galn.crhb
6.1_Neuro
9_kiss1
14.0_galn
14.1_prlh2
15.0_trh
15.1_trh
24.0_sst1.1.nts
24.1_Neuro
35.0_avp.crhb
35.1_avp
40.0_th
40.1_th
44_oxt
45_sst1.1
48_th2.th
49_npy.sst1.1
erbb4b
gene
0 1 2 3 4 5
Genes
erbb4b
Peaks
Links
score
0.10
0.05
0.00
39300000
39400000
39500000
39600000
chr9 position (bp)

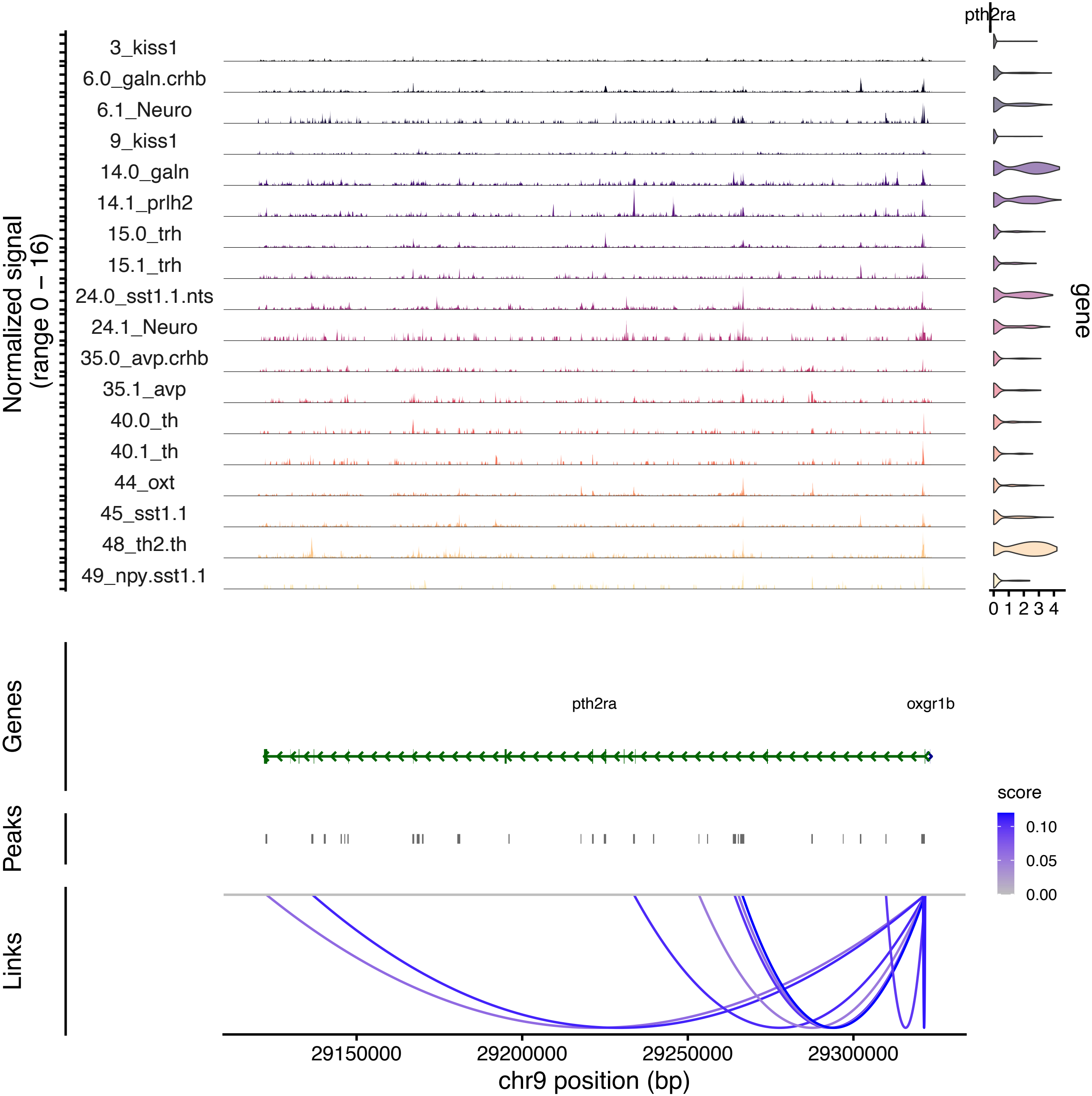

pth2ra
Normalized signal
(range 0 – 16)
3_kiss1
6.0_galn.crhb
6.1_Neuro
9_kiss1
14.0_galn
14.1_prlh2
15.0_trh
15.1_trh
24.0_sst1.1.nts
24.1_Neuro
35.0_avp.crhb
35.1_avp
40.0_th
40.1_th
44_oxt
45_sst1.1
48_th2.th
49_npy.sst1.1
gene
0 1 2 3 4
Genes
pth2ra
oxgr1b
Peaks
score
0.10
0.05
0.00
Links
29150000
29200000
29250000
29300000
chr9 position (bp)

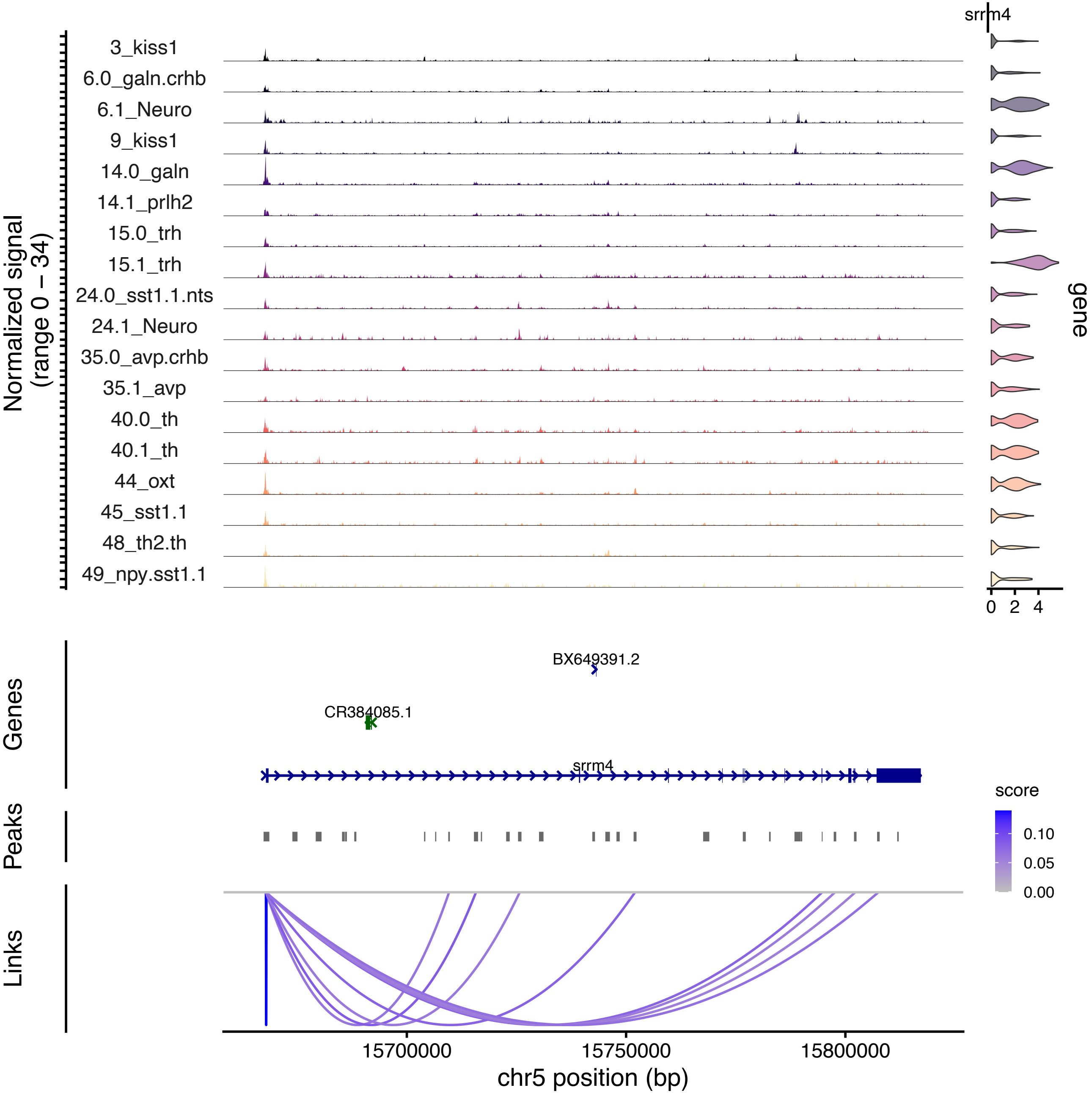

srrm4
Normalized signal
(range 0 – 34)
3_kiss1
6.0_galn.crhb
6.1_Neuro
9_kiss1
14.0_galn
14.1_prlh2
15.0_trh
15.1_trh
24.0_sst1.1.nts
24.1_Neuro
35.0_avp.crhb
35.1_avp
40.0_th
40.1_th
44_oxt
45_sst1.1
48_th2.th
49_npy.sst1.1
gene
0 2 4
Genes
BX649391.2
CR384085.1
srrm4
Peaks
Links
score
0.10
0.05
0.00
15700000
15750000
15800000
chr5 position (bp)

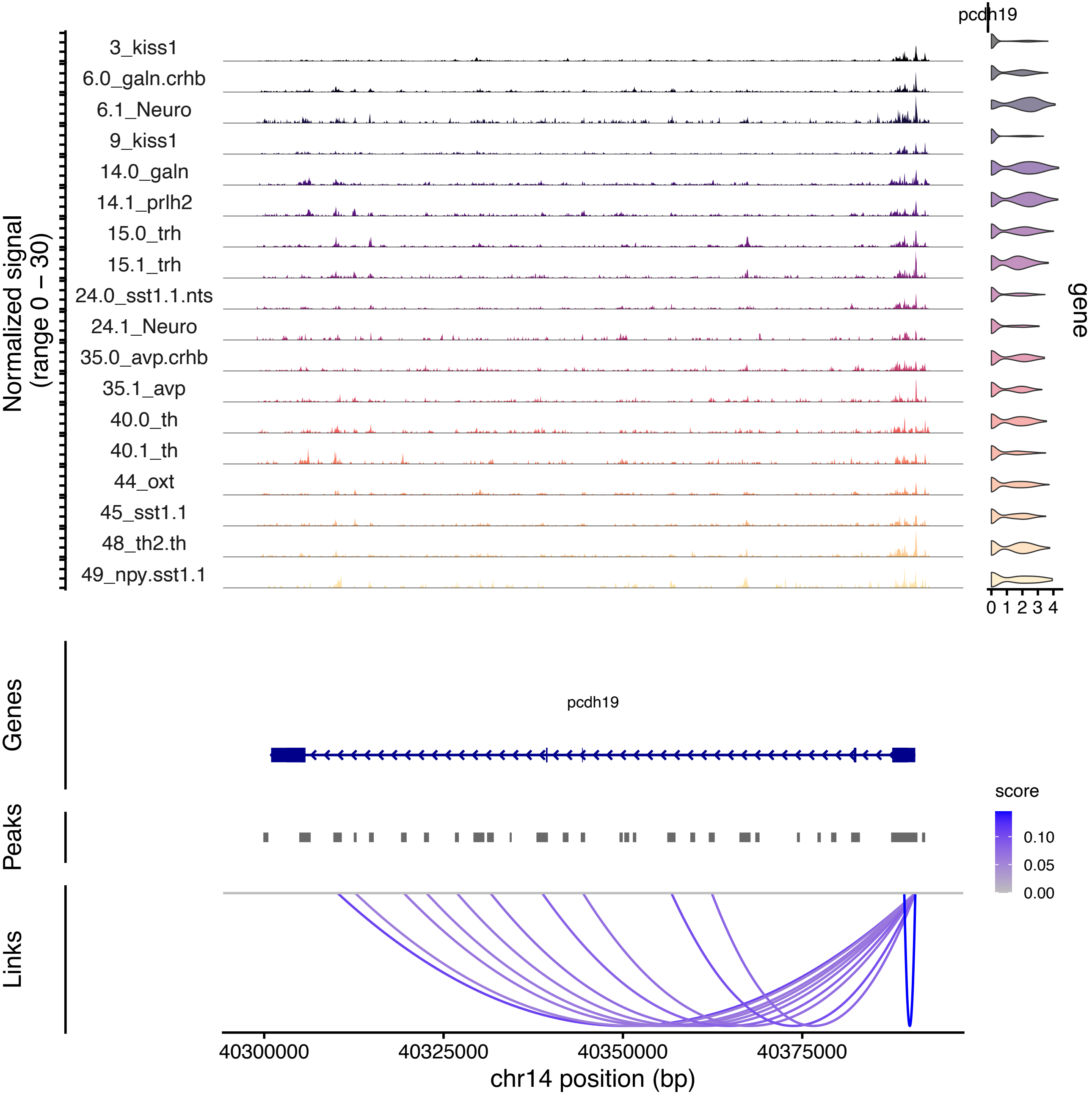

pcdh19
Normalized signal
(range 0 – 30)
3_kiss1
6.0_galn.crhb
6.1_Neuro
9_kiss1
14.0_galn
14.1_prlh2
15.0_trh
15.1_trh
24.0_sst1.1.nts
24.1_Neuro
35.0_avp.crhb
35.1_avp
40.0_th
40.1_th
44_oxt
45_sst1.1
48_th2.th
49_npy.sst1.1
gene
0 1 2 3 4
Genes
pcdh19
Peaks
Links
score
0.10
0.05
0.00
40300000
40325000
40350000
40375000
chr14 position (bp)

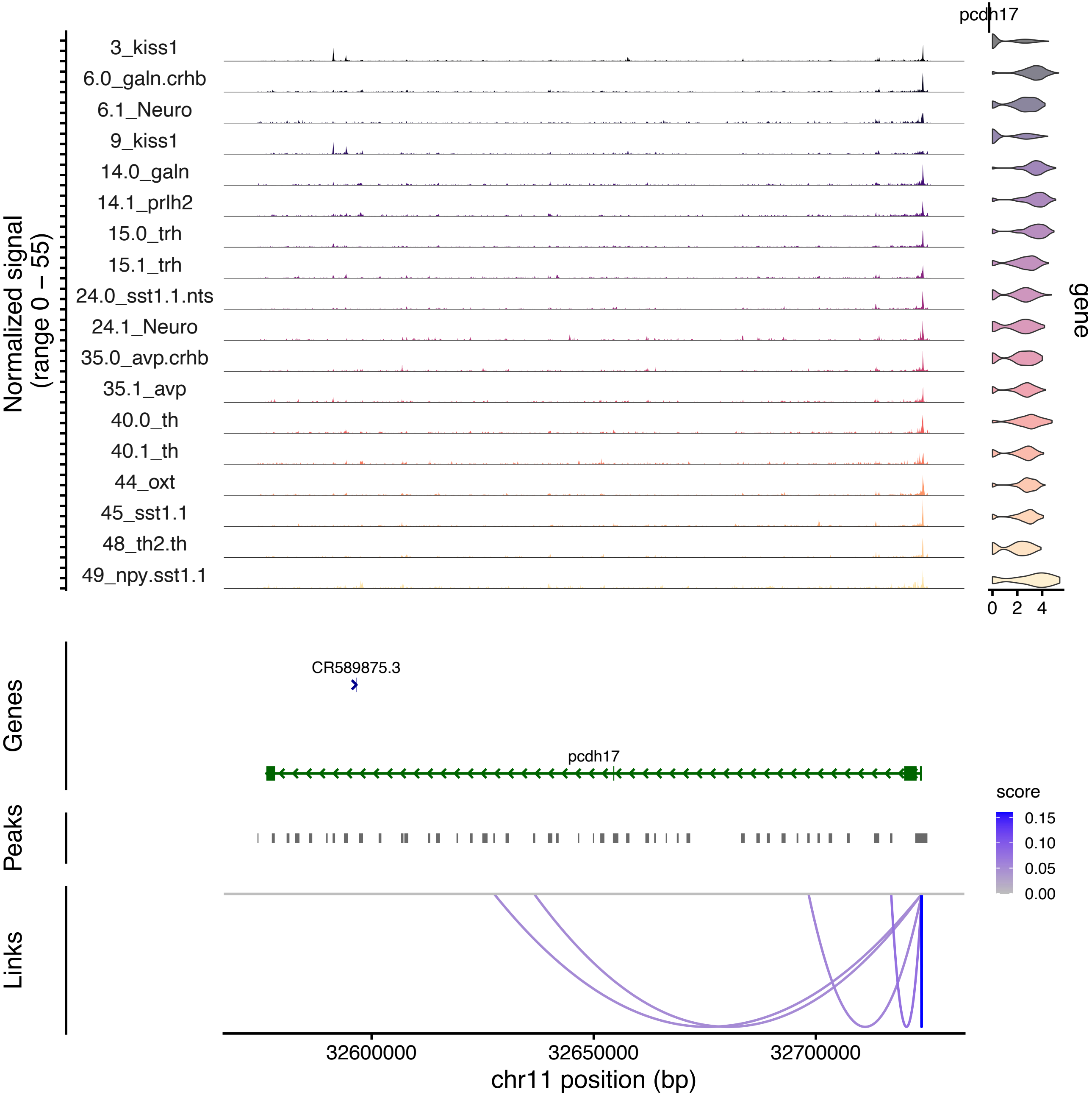

pcdh17
Normalized signal
(range 0 – 55)
3_kiss1
6.0_galn.crhb
6.1_Neuro
9_kiss1
14.0_galn
14.1_prlh2
15.0_trh
15.1_trh
24.0_sst1.1.nts
24.1_Neuro
35.0_avp.crhb
35.1_avp
40.0_th
40.1_th
44_oxt
45_sst1.1
48_th2.th
49_npy.sst1.1
gene
0 2 4
Genes
CR589875.3
pcdh17
Peaks
Links
score
0.15
0.10
0.05
0.00
32600000 32650000 32700000
chr11 position (bp)

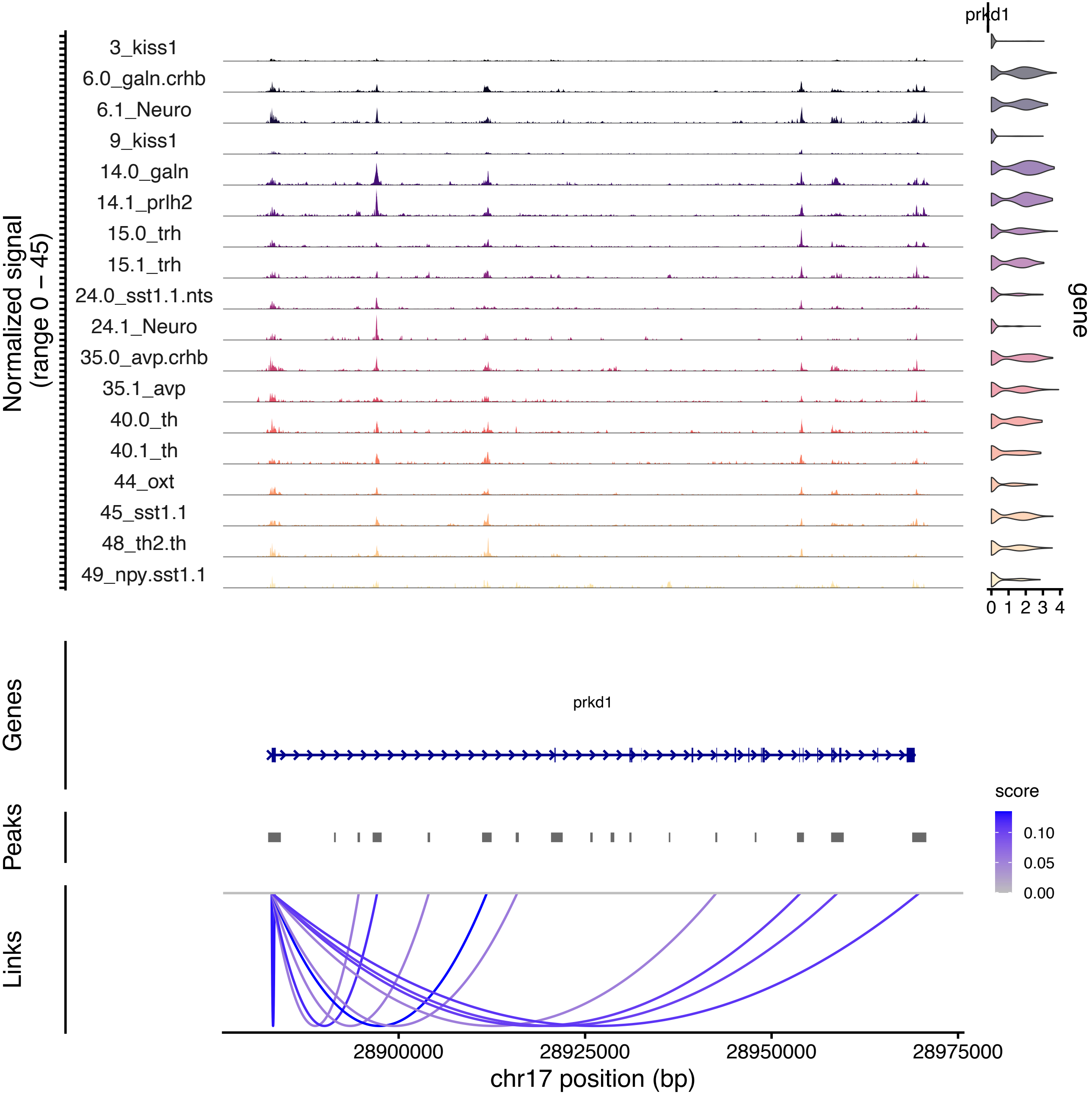

prkd1
Normalized signal
(range 0 – 45)
3_kiss1
6.0_galn.crhb
6.1_Neuro
9_kiss1
14.0_galn
14.1_prlh2
15.0_trh
15.1_trh
24.0_sst1.1.nts
24.1_Neuro
35.0_avp.crhb
35.1_avp
40.0_th
40.1_th
44_oxt
45_sst1.1
48_th2.th
49_npy.sst1.1
gene
0 1 2 3 4
Genes
prkd1
Peaks
Links
score
0.10
0.05
0.00
28900000 28925000 28950000 28975000
chr17 position (bp)

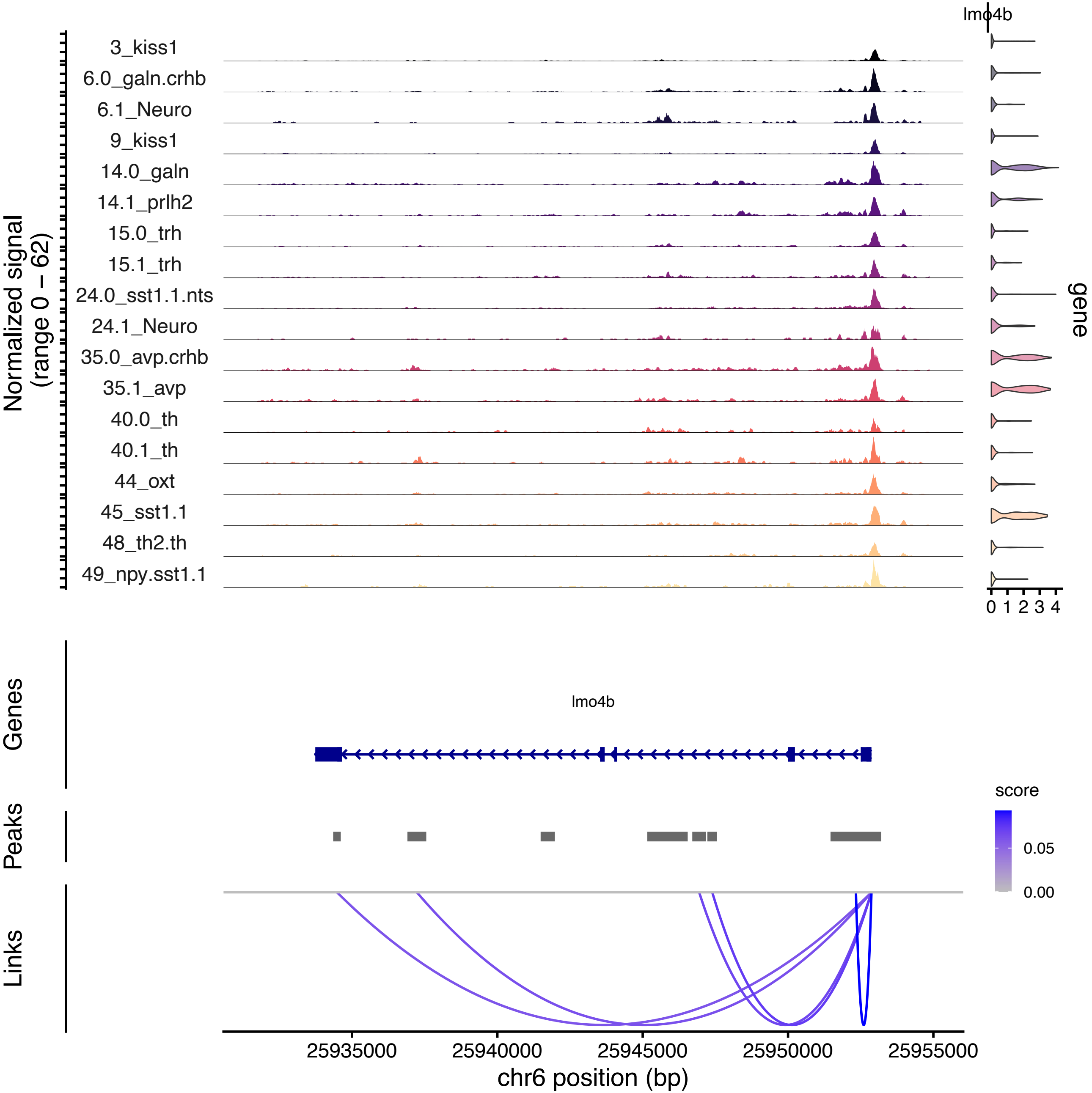

lmo4b
Normalized signal
(range 0 – 62)
3_kiss1
6.0_galn.crhb
6.1_Neuro
9_kiss1
14.0_galn
14.1_prlh2
15.0_trh
15.1_trh
24.0_sst1.1.nts
24.1_Neuro
35.0_avp.crhb
35.1_avp
40.0_th
40.1_th
44_oxt
45_sst1.1
48_th2.th
49_npy.sst1.1
gene
0 1 2 3 4
Genes
lmo4b
Peaks
score
0.05
0.00
Links
25935000 25940000 25945000 25950000 25955000
chr6 position (bp)

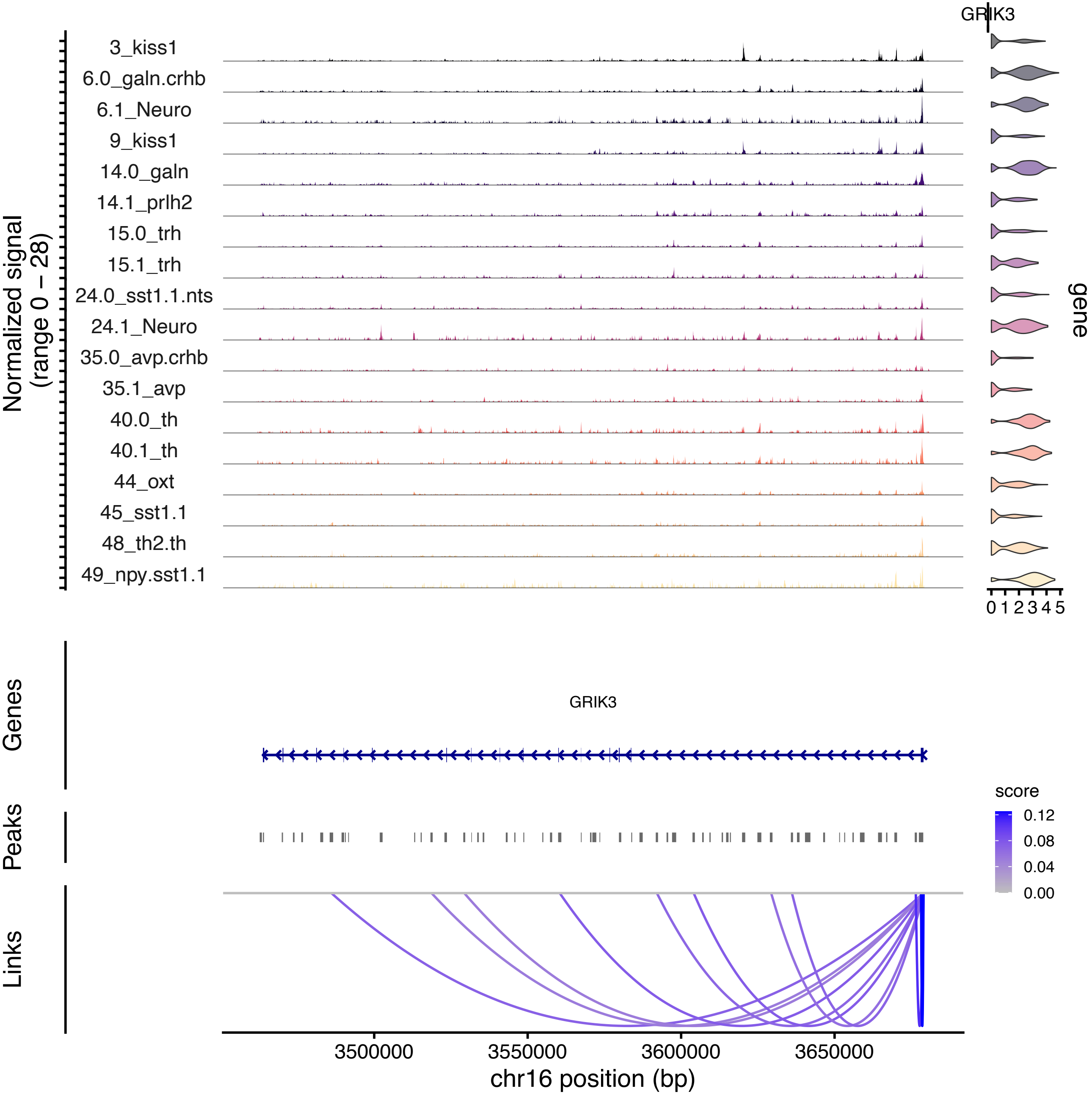

GRIK3
Normalized signal
(range 0 – 28)
3_kiss1
6.0_galn.crhb
6.1_Neuro
9_kiss1
14.0_galn
14.1_prlh2
15.0_trh
15.1_trh
24.0_sst1.1.nts
24.1_Neuro
35.0_avp.crhb
35.1_avp
40.0_th
40.1_th
44_oxt
45_sst1.1
48_th2.th
49_npy.sst1.1
gene
0 1 2 3 4 5
Genes
GRIK3
Peaks
score
0.12
0.08
0.04
0.00
Links
3500000
3550000
3600000
3650000
chr16 position (bp)

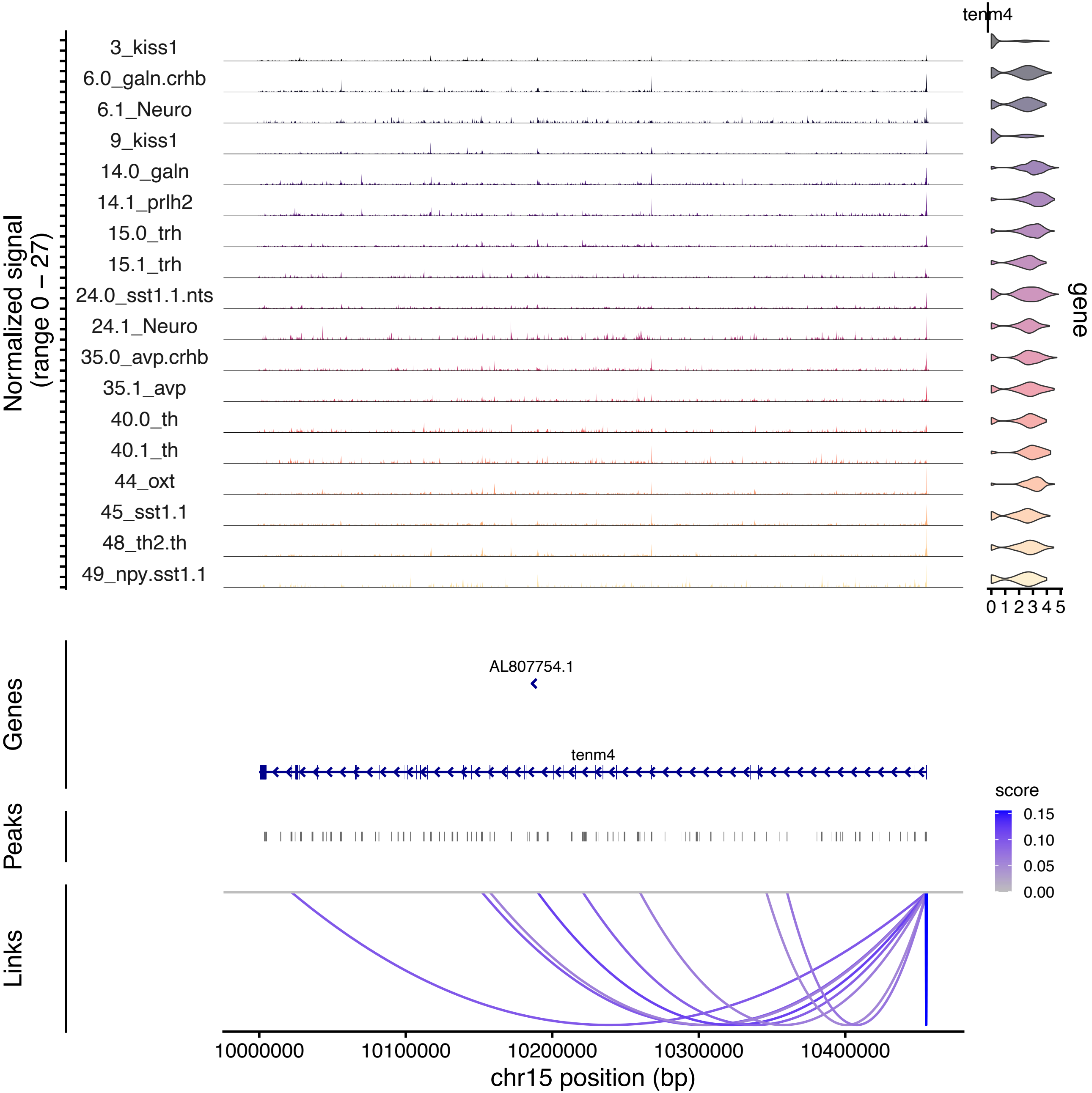

tenm4
Normalized signal
(range 0 – 27)
3_kiss1
6.0_galn.crhb
6.1_Neuro
9_kiss1
14.0_galn
14.1_prlh2
15.0_trh
15.1_trh
24.0_sst1.1.nts
24.1_Neuro
35.0_avp.crhb
35.1_avp
40.0_th
40.1_th
44_oxt
45_sst1.1
48_th2.th
49_npy.sst1.1
gene
0 1 2 3 4 5
Genes
AL807754.1
tenm4
Peaks
score
0.15
0.10
0.05
0.00
Links
10000000
10100000
10200000
10300000
10400000
chr15 position (bp)

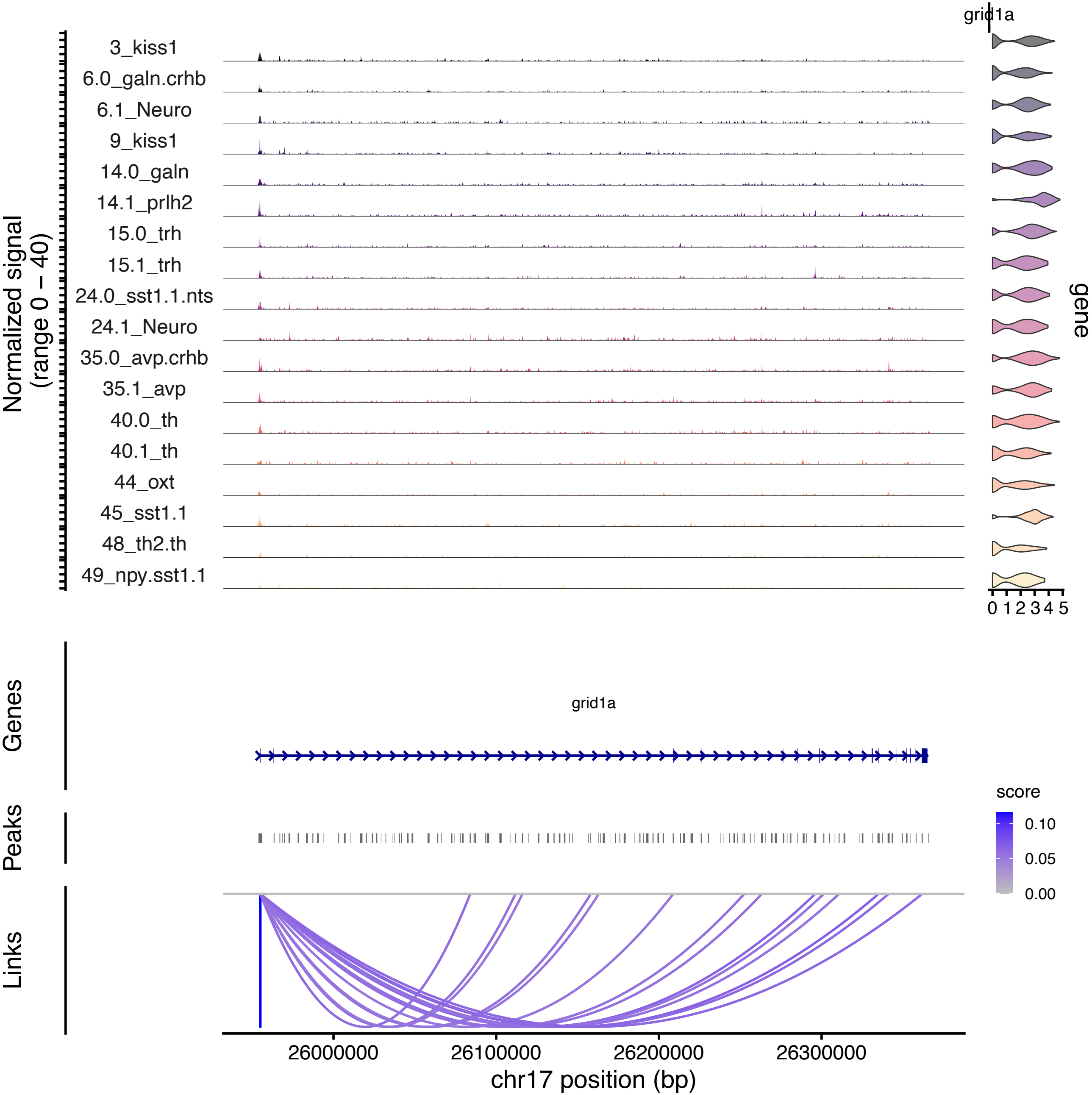

grid1a
Normalized signal
(range 0 – 40)
3_kiss1
6.0_galn.crhb
6.1_Neuro
9_kiss1
14.0_galn
14.1_prlh2
15.0_trh
15.1_trh
24.0_sst1.1.nts
24.1_Neuro
35.0_avp.crhb
35.1_avp
40.0_th
40.1_th
44_oxt
45_sst1.1
48_th2.th
49_npy.sst1.1
gene
0 1 2 3 4 5
Genes
grid1a
Peaks
score
0.10
0.05
0.00
Links
26000000
26100000
26200000
26300000
chr17 position (bp)

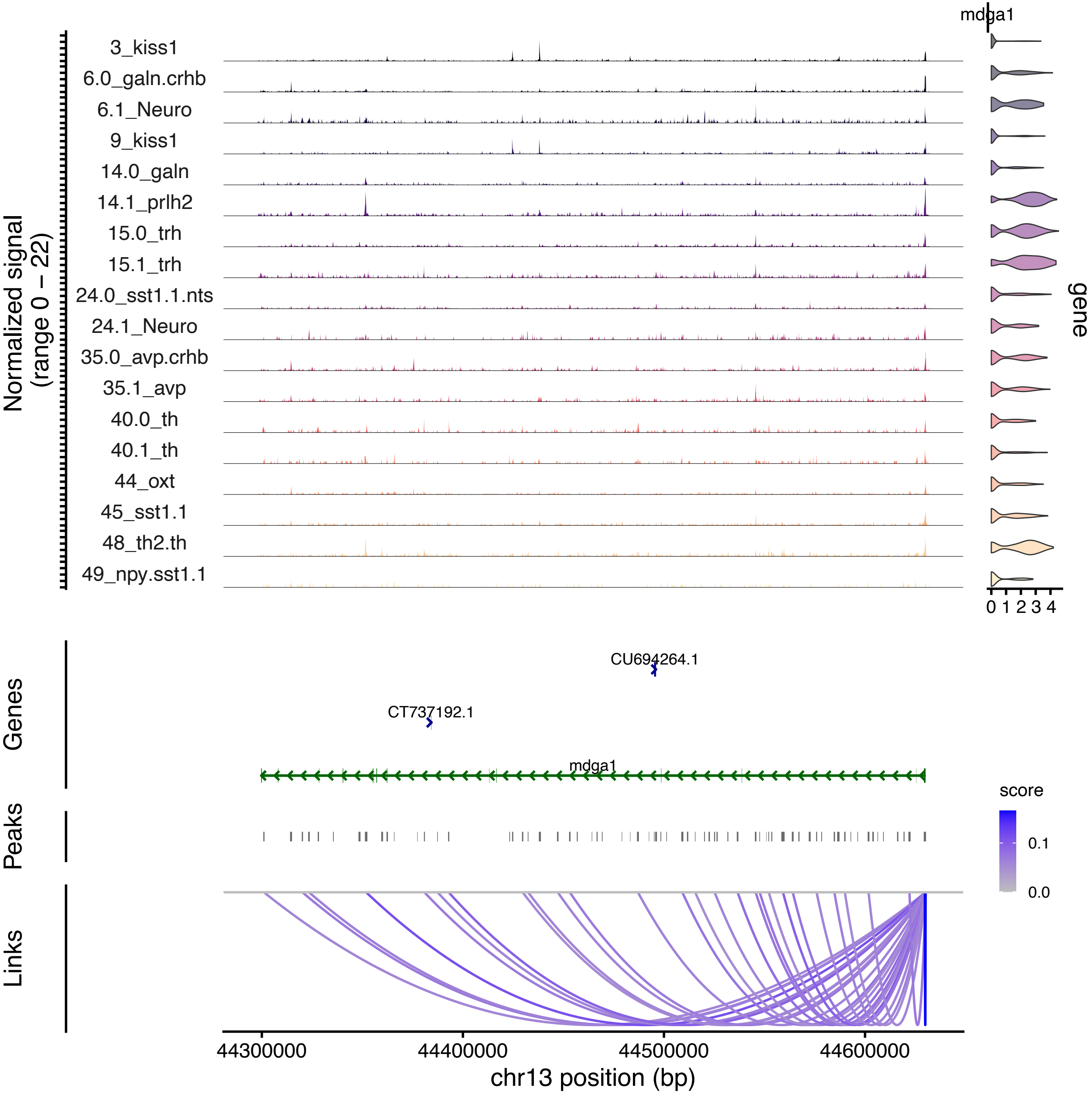

mdga1
Normalized signal
(range 0 – 22)
3_kiss1
6.0_galn.crhb
6.1_Neuro
9_kiss1
14.0_galn
14.1_prlh2
15.0_trh
15.1_trh
24.0_sst1.1.nts
24.1_Neuro
35.0_avp.crhb
35.1_avp
40.0_th
40.1_th
44_oxt
45_sst1.1
48_th2.th
49_npy.sst1.1
gene
0 1 2 3 4
Genes
CU694264.1
CT737192.1
mdga1
Peaks
Links
score
0.1
0.0
44300000
44400000
44500000
44600000
chr13 position (bp)

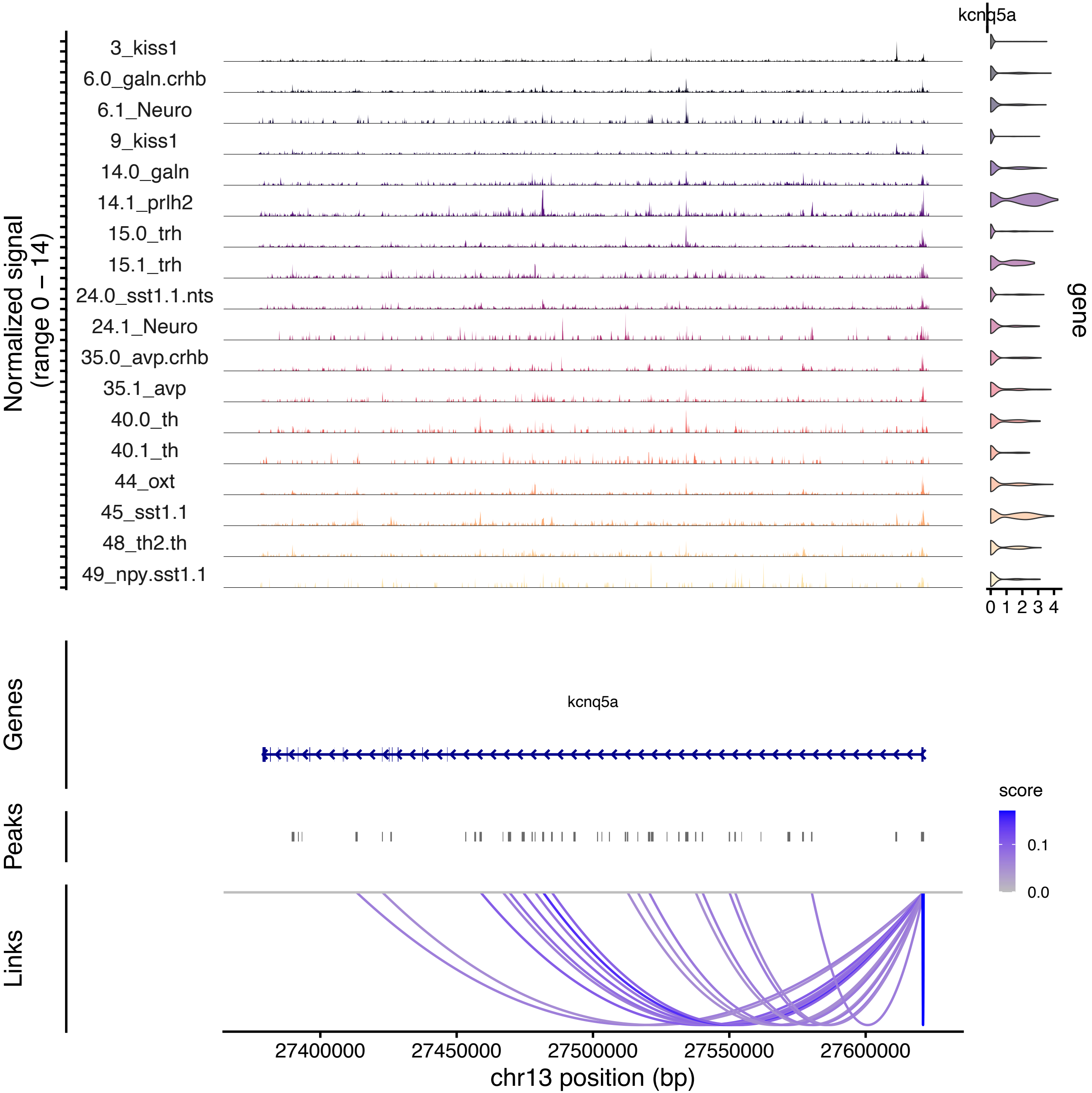

kcnq5a
Normalized signal
(range 0 – 14)
3_kiss1
6.0_galn.crhb
6.1_Neuro
9_kiss1
14.0_galn
14.1_prlh2
15.0_trh
15.1_trh
24.0_sst1.1.nts
24.1_Neuro
35.0_avp.crhb
35.1_avp
40.0_th
40.1_th
44_oxt
45_sst1.1
48_th2.th
49_npy.sst1.1
gene
0 1 2 3 4
Genes
kcnq5a
Peaks
Links
score
0.1
0.0
27400000 27450000 27500000 27550000 27600000
chr13 position (bp)

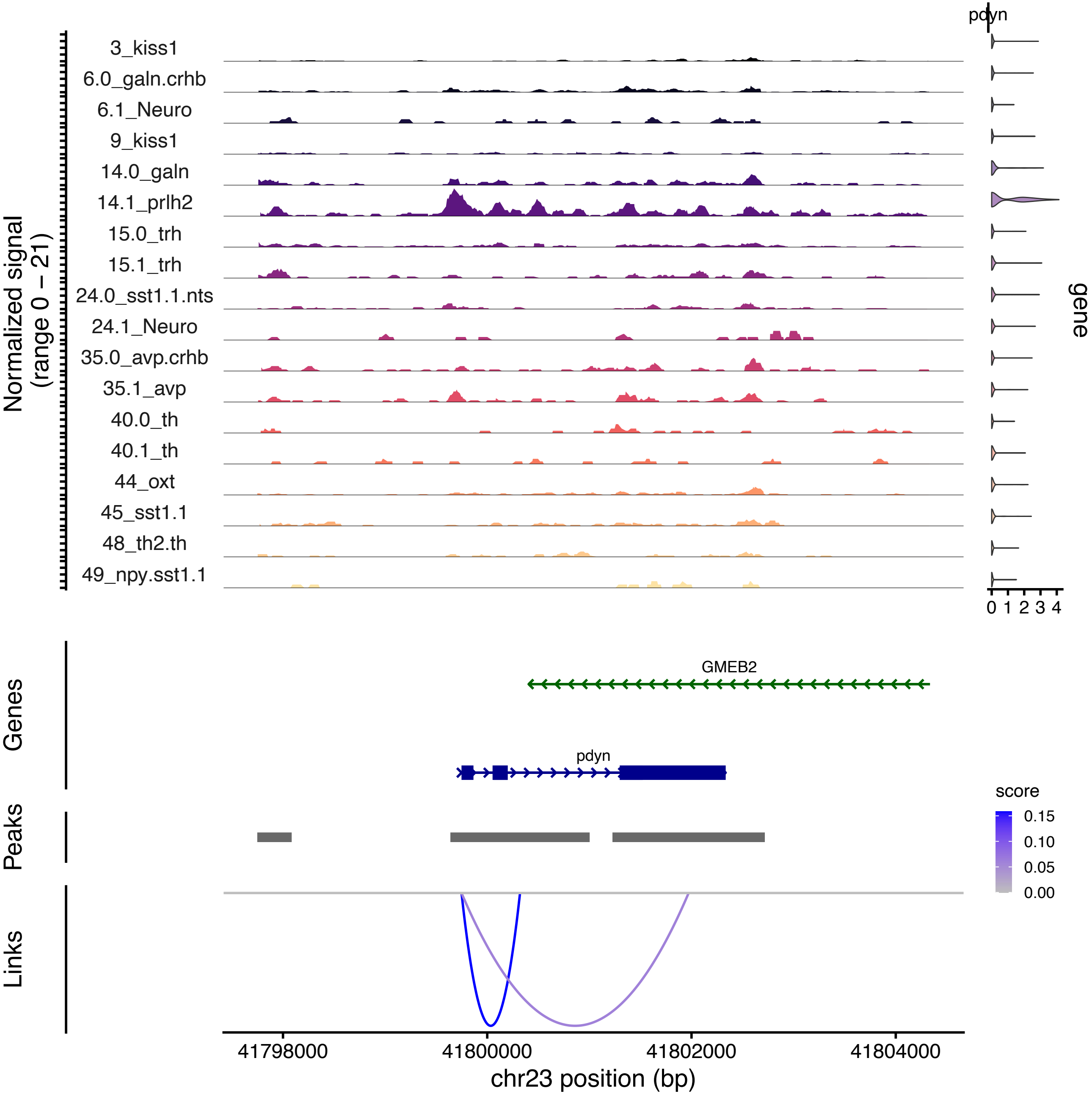

pdyn
Normalized signal
(range 0 – 21)
3_kiss1
6.0_galn.crhb
6.1_Neuro
9_kiss1
14.0_galn
14.1_prlh2
15.0_trh
15.1_trh
24.0_sst1.1.nts
24.1_Neuro
35.0_avp.crhb
35.1_avp
40.0_th
40.1_th
44_oxt
45_sst1.1
48_th2.th
49_npy.sst1.1
gene
0 1 2 3 4
Genes
GMEB2
pdyn
Peaks
Links
score
0.15
0.10
0.05
0.00
41798000
41800000
41802000
41804000
chr23 position (bp)

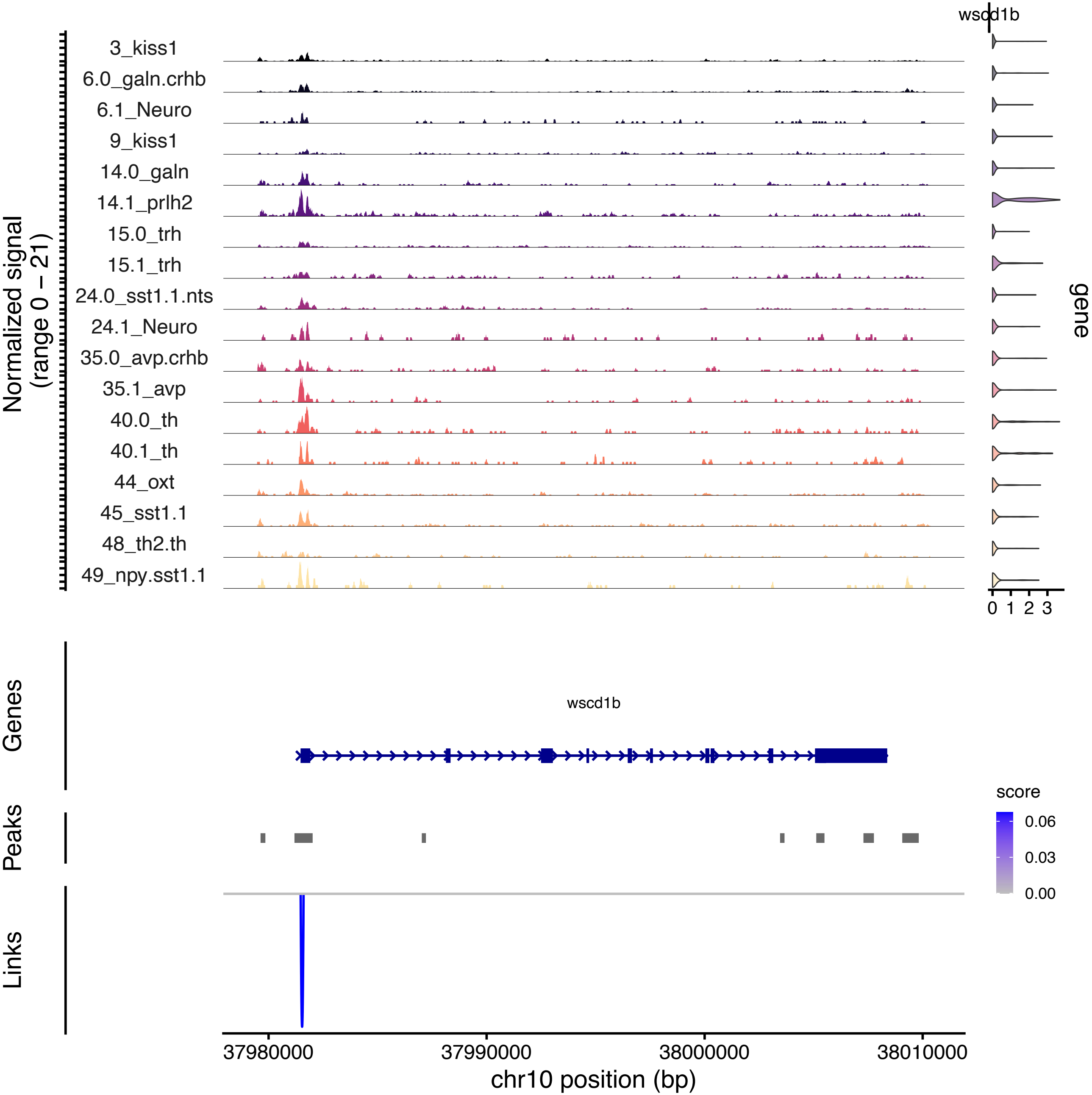

wscd1b
Normalized signal
(range 0 – 21)
3_kiss1
6.0_galn.crhb
6.1_Neuro
9_kiss1
14.0_galn
14.1_prlh2
15.0_trh
15.1_trh
24.0_sst1.1.nts
24.1_Neuro
35.0_avp.crhb
35.1_avp
40.0_th
40.1_th
44_oxt
45_sst1.1
48_th2.th
49_npy.sst1.1
gene
0 1 2 3
Genes
wscd1b
Peaks
score
0.06
0.03
0.00
Links
37980000 37990000 38000000 38010000
chr10 position (bp)

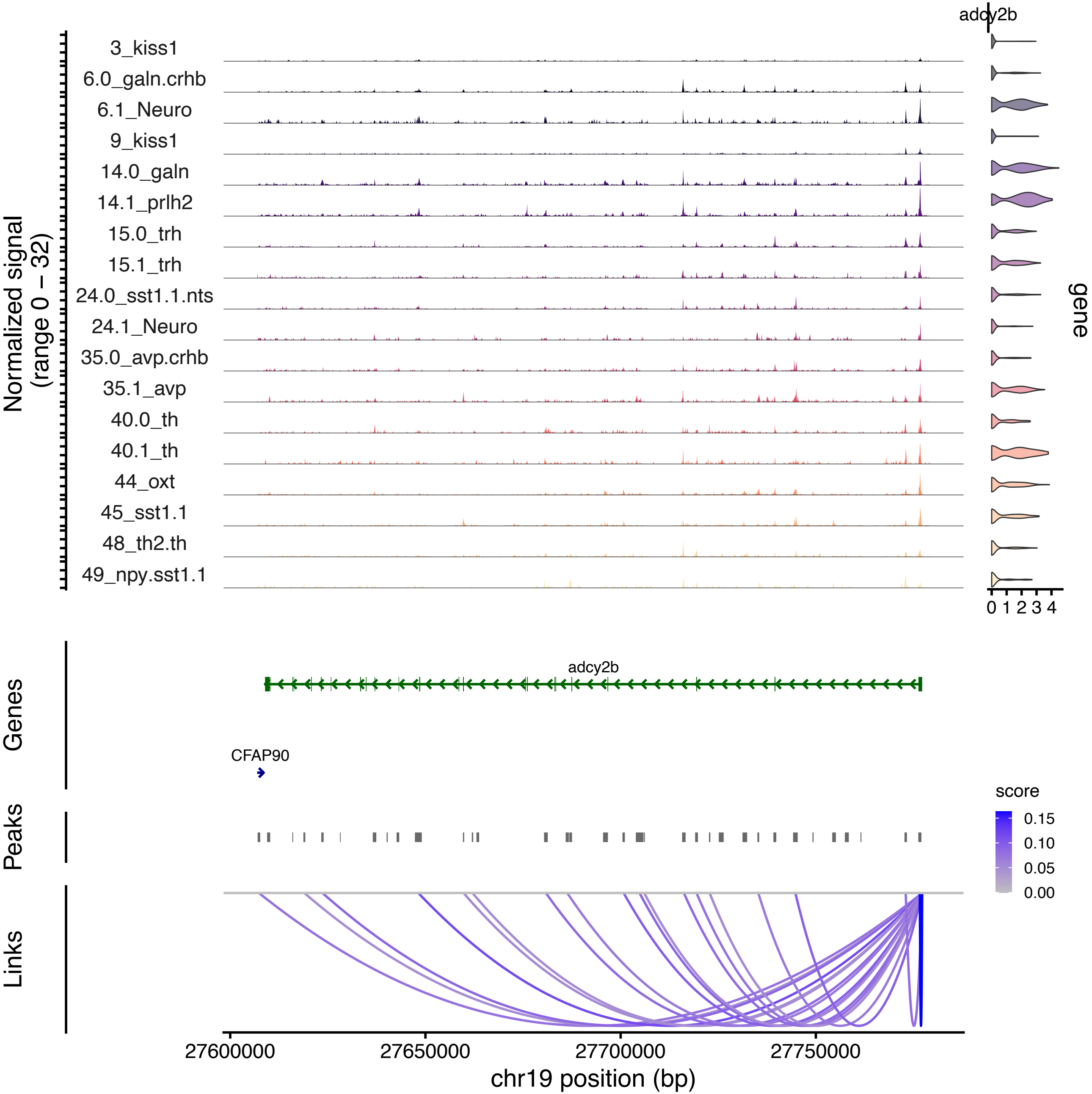

adcy2b
Normalized signal
(range 0 – 32)
3_kiss1
6.0_galn.crhb
6.1_Neuro
9_kiss1
14.0_galn
14.1_prlh2
15.0_trh
15.1_trh
24.0_sst1.1.nts
24.1_Neuro
35.0_avp.crhb
35.1_avp
40.0_th
40.1_th
44_oxt
45_sst1.1
48_th2.th
49_npy.sst1.1
gene
0 1 2 3 4
Genes
adcy2b
CFAP90
Peaks
score
0.15
0.10
0.05
0.00
Links
27600000
27650000
27700000
27750000
chr19 position (bp)

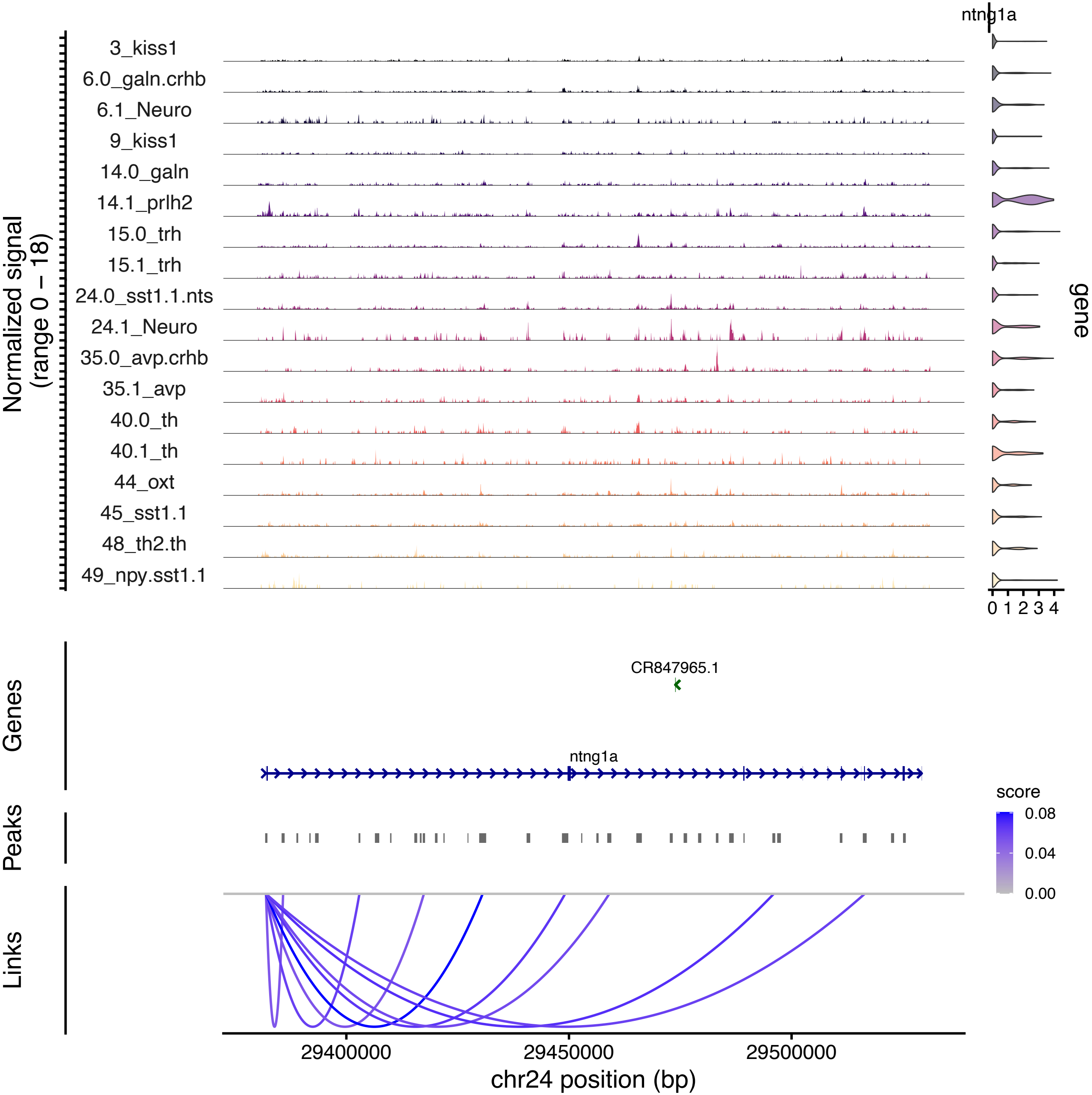

ntng1a
Normalized signal
(range 0 – 18)
3_kiss1
6.0_galn.crhb
6.1_Neuro
9_kiss1
14.0_galn
14.1_prlh2
15.0_trh
15.1_trh
24.0_sst1.1.nts
24.1_Neuro
35.0_avp.crhb
35.1_avp
40.0_th
40.1_th
44_oxt
45_sst1.1
48_th2.th
49_npy.sst1.1
gene
0 1 2 3 4
Genes
CR847965.1
ntng1a
Peaks
score
0.08
0.04
0.00
Links
29400000
29450000
29500000
chr24 position (bp)

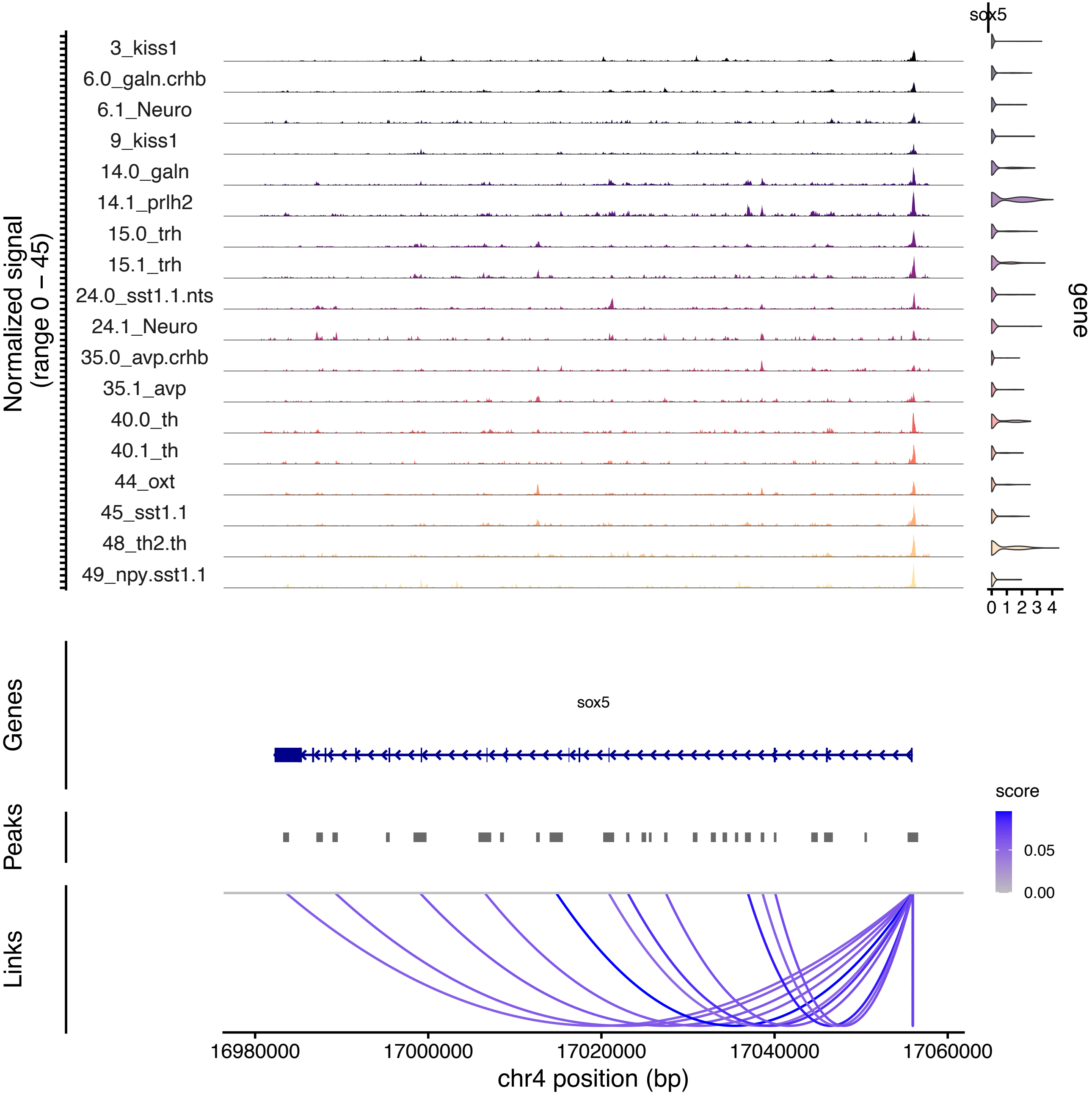

sox5
Normalized signal
(range 0 – 45)
3_kiss1
6.0_galn.crhb
6.1_Neuro
9_kiss1
14.0_galn
14.1_prlh2
15.0_trh
15.1_trh
24.0_sst1.1.nts
24.1_Neuro
35.0_avp.crhb
35.1_avp
40.0_th
40.1_th
44_oxt
45_sst1.1
48_th2.th
49_npy.sst1.1
gene
0 1 2 3 4
Genes
sox5
Peaks
score
0.05
0.00
Links
16980000 17000000 17020000 17040000 17060000
chr4 position (bp)

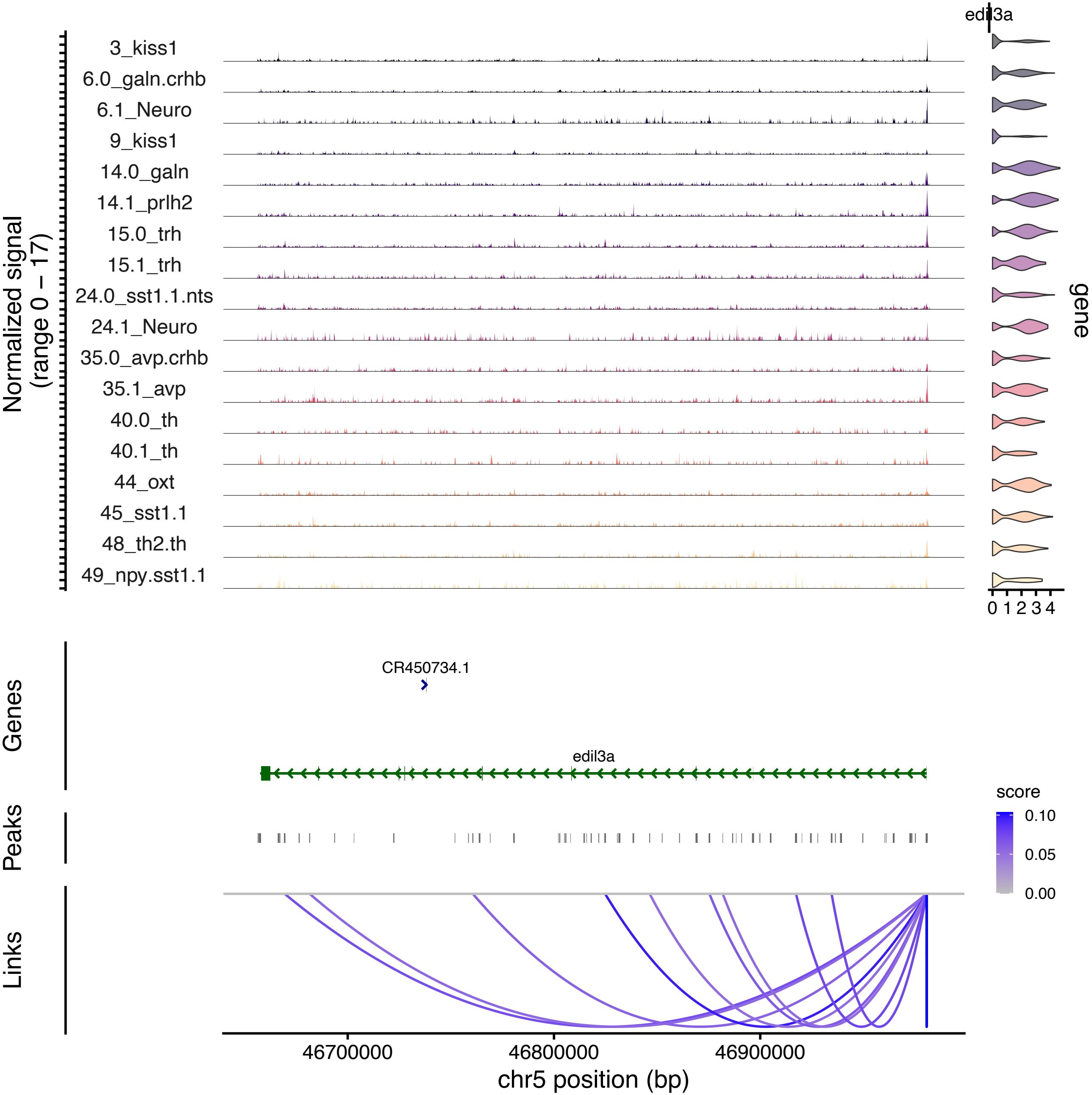

edil3a
Normalized signal
(range 0 – 17)
3_kiss1
6.0_galn.crhb
6.1_Neuro
9_kiss1
14.0_galn
14.1_prlh2
15.0_trh
15.1_trh
24.0_sst1.1.nts
24.1_Neuro
35.0_avp.crhb
35.1_avp
40.0_th
40.1_th
44_oxt
45_sst1.1
48_th2.th
49_npy.sst1.1
gene
0 1 2 3 4
Genes
CR450734.1
edil3a
Peaks
score
0.10
0.05
0.00
Links
46700000
46800000
46900000
chr5 position (bp)

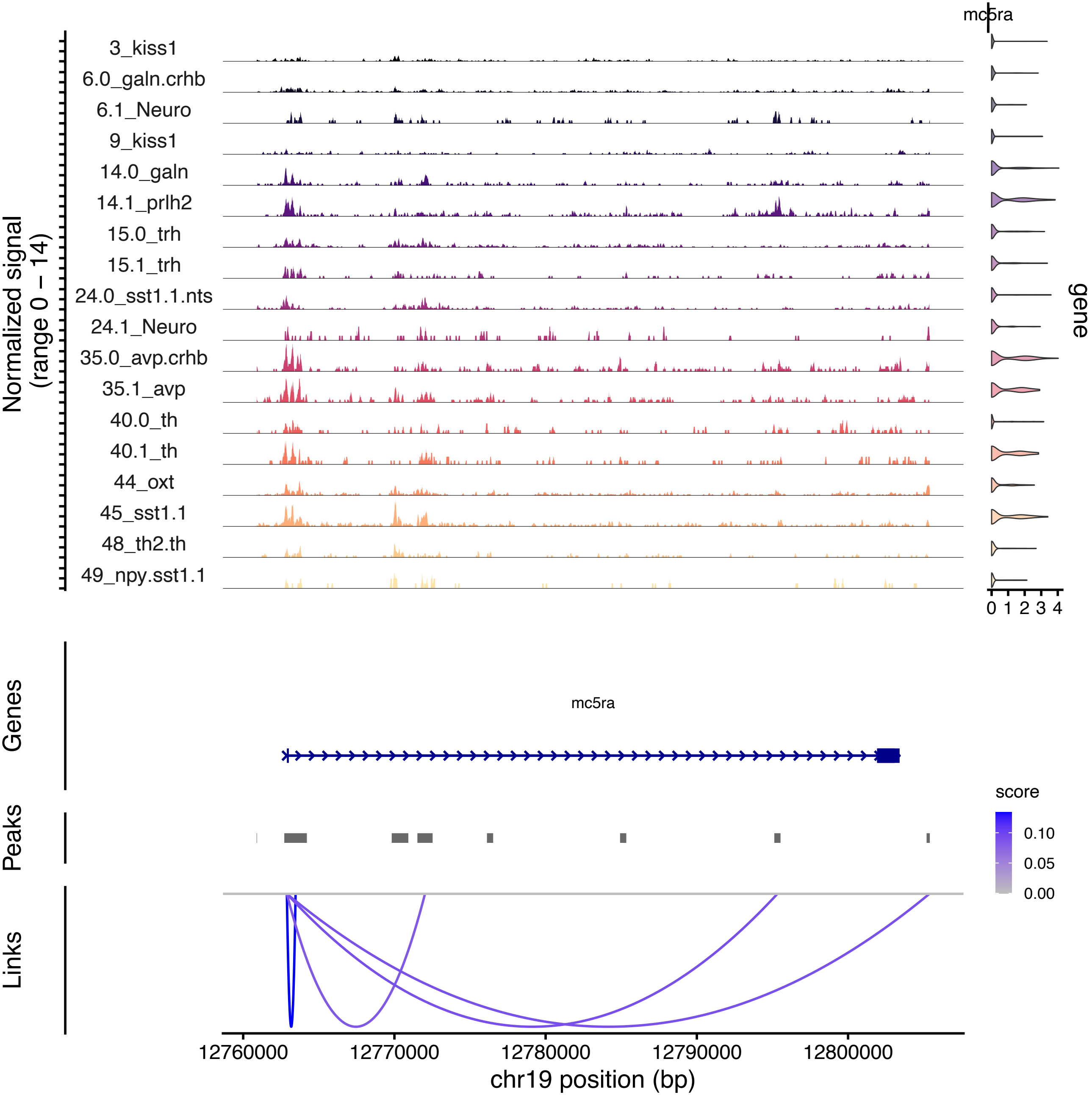

mc5ra
Normalized signal
(range 0 – 14)
3_kiss1
6.0_galn.crhb
6.1_Neuro
9_kiss1
14.0_galn
14.1_prlh2
15.0_trh
15.1_trh
24.0_sst1.1.nts
24.1_Neuro
35.0_avp.crhb
35.1_avp
40.0_th
40.1_th
44_oxt
45_sst1.1
48_th2.th
49_npy.sst1.1
gene
0 1 2 3 4
Genes
mc5ra
Peaks
score
0.10
0.05
0.00
Links
12760000 12770000 12780000 12790000 12800000
chr19 position (bp)

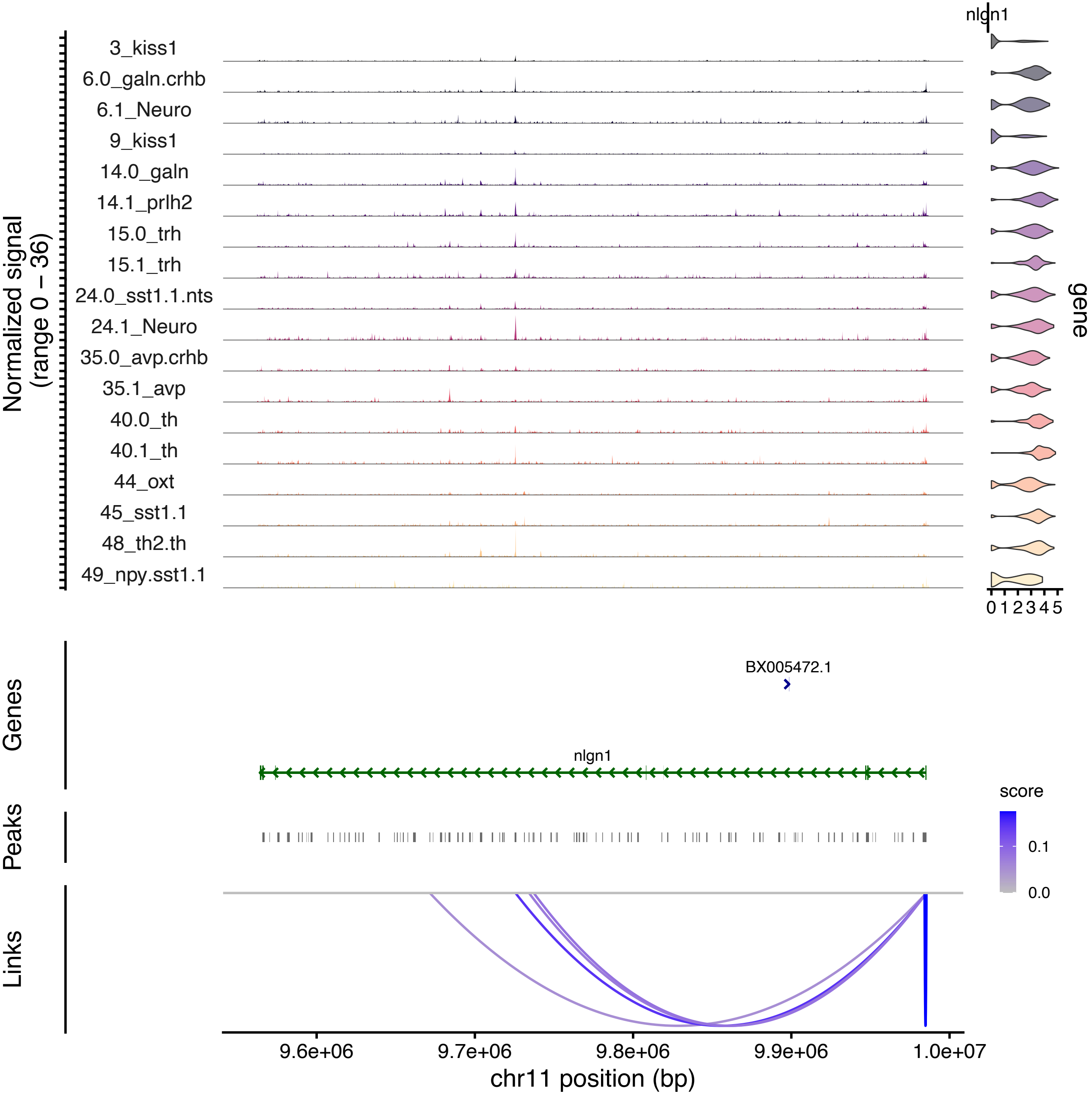

nlgn1
Normalized signal
(range 0 – 36)
3_kiss1
6.0_galn.crhb
6.1_Neuro
9_kiss1
14.0_galn
14.1_prlh2
15.0_trh
15.1_trh
24.0_sst1.1.nts
24.1_Neuro
35.0_avp.crhb
35.1_avp
40.0_th
40.1_th
44_oxt
45_sst1.1
48_th2.th
49_npy.sst1.1
gene
0 1 2 3 4 5
Genes
BX005472.1
nlgn1
Peaks
score
0.1
0.0
Links
9.6e+06
9.7e+06
9.8e+06
9.9e+06
1.0e+07
chr11 position (bp)

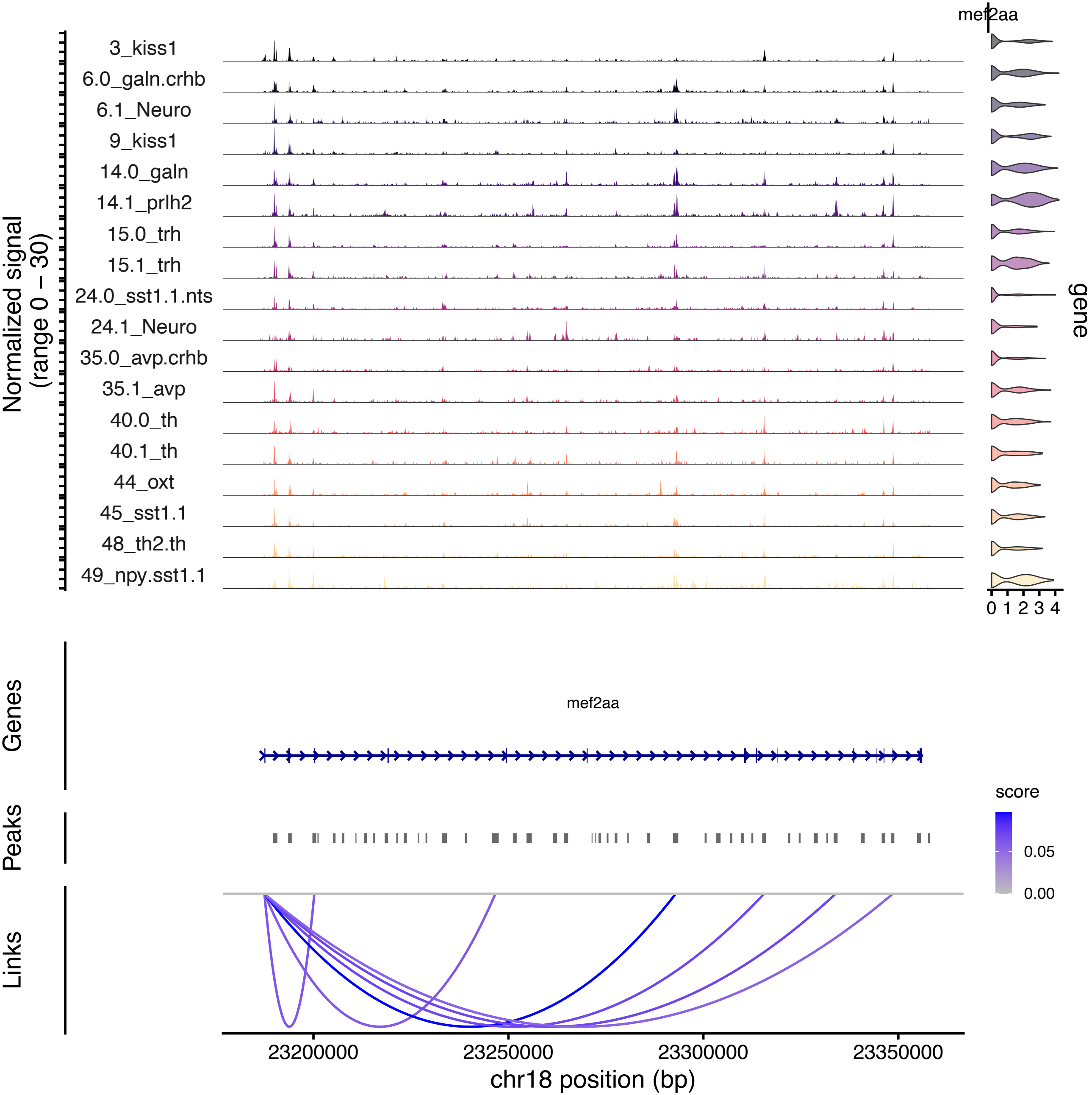

Normalized signal
(range 0 – 30)
3_kiss1
6.0_galn.crhb
6.1_Neuro
9_kiss1
14.0_galn
14.1_prlh2
15.0_trh
15.1_trh
24.0_sst1.1.nts
24.1_Neuro
35.0_avp.crhb
35.1_avp
40.0_th
40.1_th
44_oxt
45_sst1.1
48_th2.th
49_npy.sst1.1
mef2aa
gene
0 1 2 3 4
Genes
mef2aa
Peaks
score
0.05
0.00
Links
23200000
23250000
23300000
23350000
chr18 position (bp)

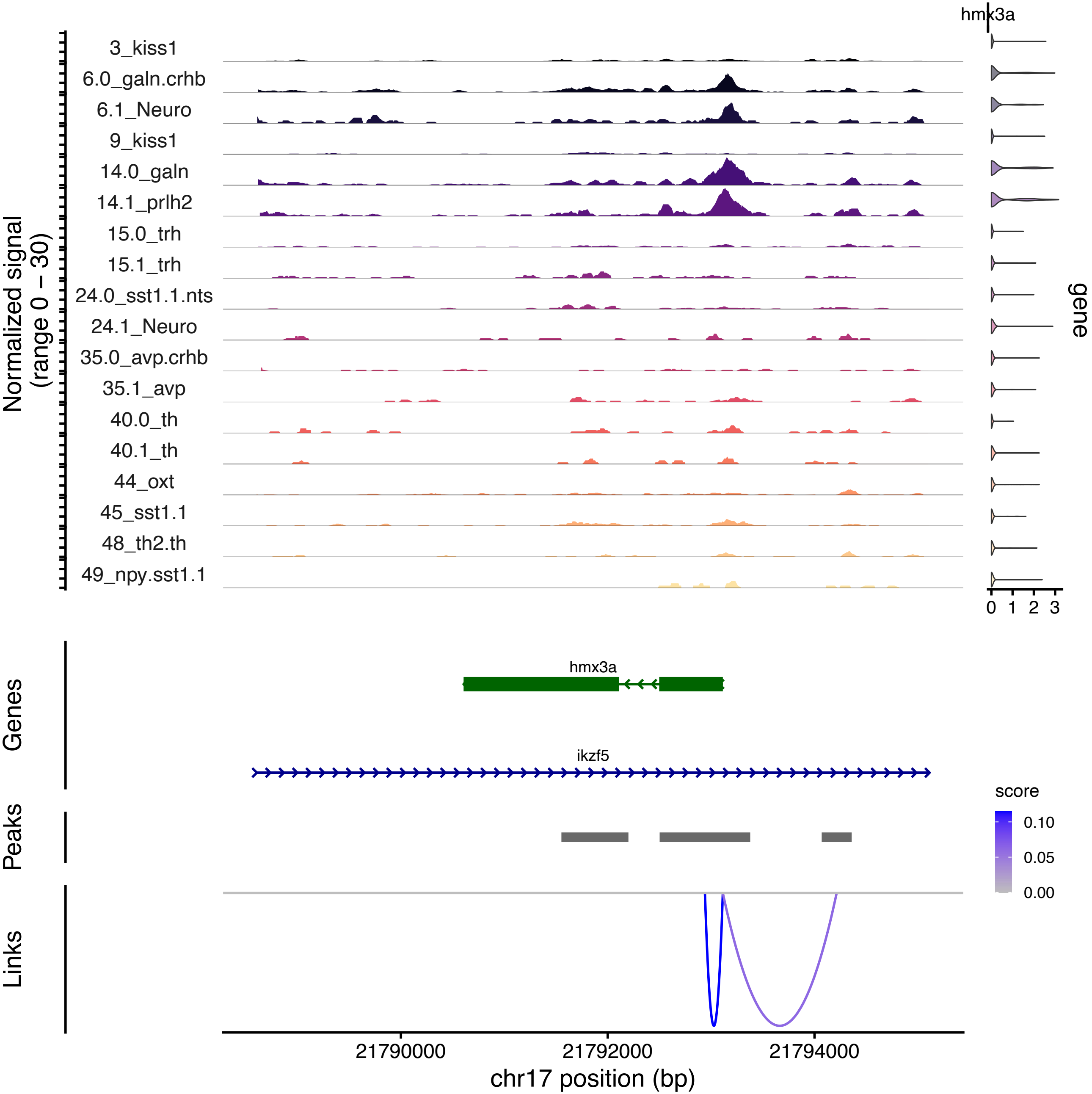

hmx3a
Normalized signal
(range 0 – 30)
3_kiss1
6.0_galn.crhb
6.1_Neuro
9_kiss1
14.0_galn
14.1_prlh2
15.0_trh
15.1_trh
24.0_sst1.1.nts
24.1_Neuro
35.0_avp.crhb
35.1_avp
40.0_th
40.1_th
44_oxt
45_sst1.1
48_th2.th
49_npy.sst1.1
gene
0 1 2 3
Genes
hmx3a
ikzf5
Peaks
score
0.10
0.05
0.00
Links
21790000
21792000
21794000
chr17 position (bp)

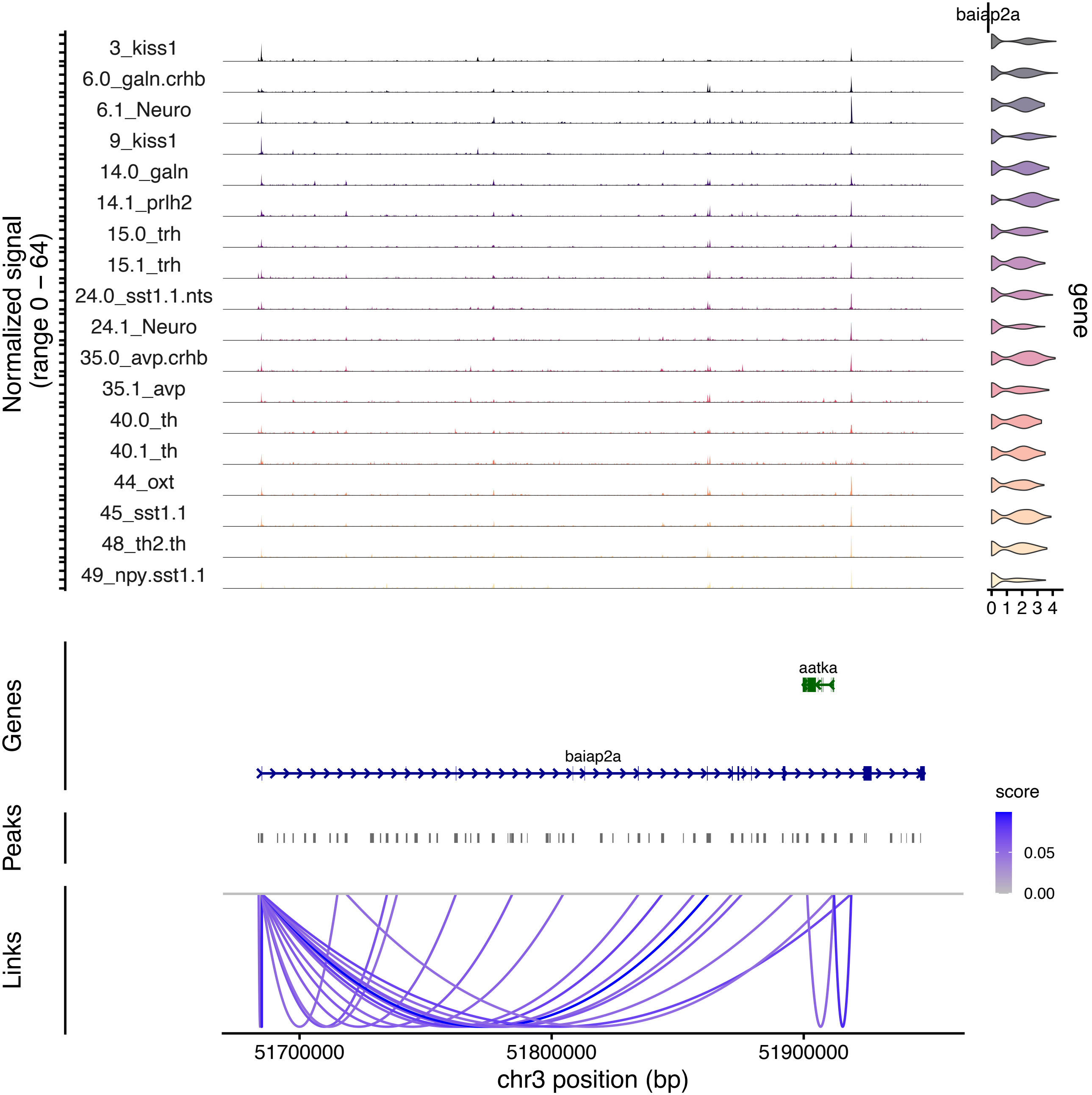

Normalized signal
(range 0 – 64)
3_kiss1
6.0_galn.crhb
6.1_Neuro
9_kiss1
14.0_galn
14.1_prlh2
15.0_trh
15.1_trh
24.0_sst1.1.nts
24.1_Neuro
35.0_avp.crhb
35.1_avp
40.0_th
40.1_th
44_oxt
45_sst1.1
48_th2.th
49_npy.sst1.1
baiap2a
gene
0 1 2 3 4
Genes
aatka
baiap2a
Peaks
score
0.05
0.00
Links
51700000
51800000
51900000
chr3 position (bp)

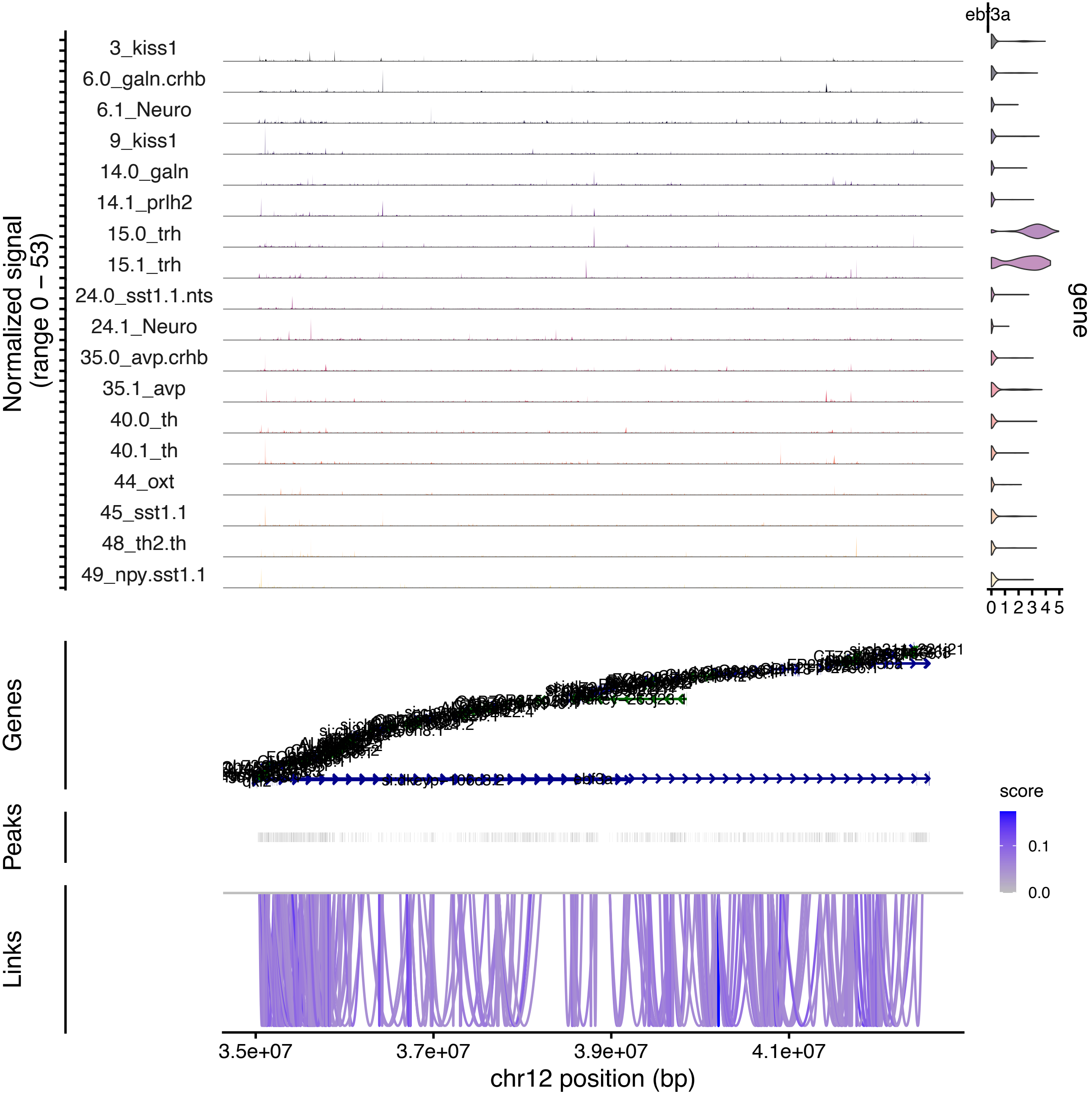

ebf3a
Normalized signal
(range 0 – 53)
3_kiss1
6.0_galn.crhb
6.1_Neuro
9_kiss1
14.0_galn
14.1_prlh2
15.0_trh
15.1_trh
24.0_sst1.1.nts
24.1_Neuro
35.0_avp.crhb
35.1_avp
40.0_th
40.1_th
44_oxt
45_sst1.1
48_th2.th
49_npy.sst1.1
gene
0 1 2 3 4 5
Genes
si:dkeyp-106c3.2
ebf3a
Peaks
score
0.1
0.0
Links
3.5e+07
3.7e+07
3.9e+07
4.1e+07
chr12 position (bp)

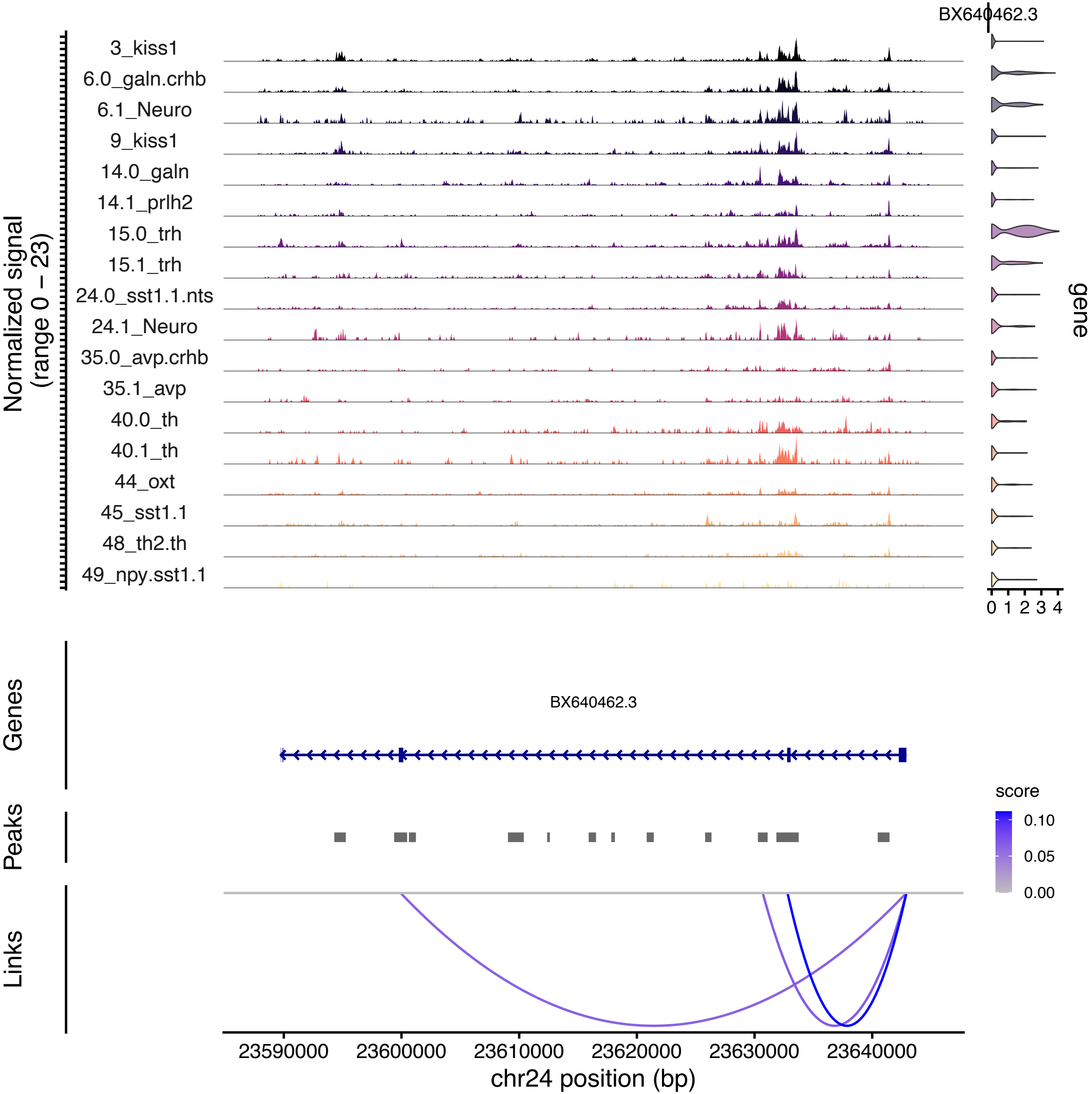

BX640462.3
Normalized signal
(range 0 – 23)
3_kiss1
6.0_galn.crhb
6.1_Neuro
9_kiss1
14.0_galn
14.1_prlh2
15.0_trh
15.1_trh
24.0_sst1.1.nts
24.1_Neuro
35.0_avp.crhb
35.1_avp
40.0_th
40.1_th
44_oxt
45_sst1.1
48_th2.th
49_npy.sst1.1
gene
0 1 2 3 4
Genes
BX640462.3
Peaks
score
0.10
0.05
0.00
Links
23590000 23600000 23610000 23620000 23630000 23640000
chr24 position (bp)

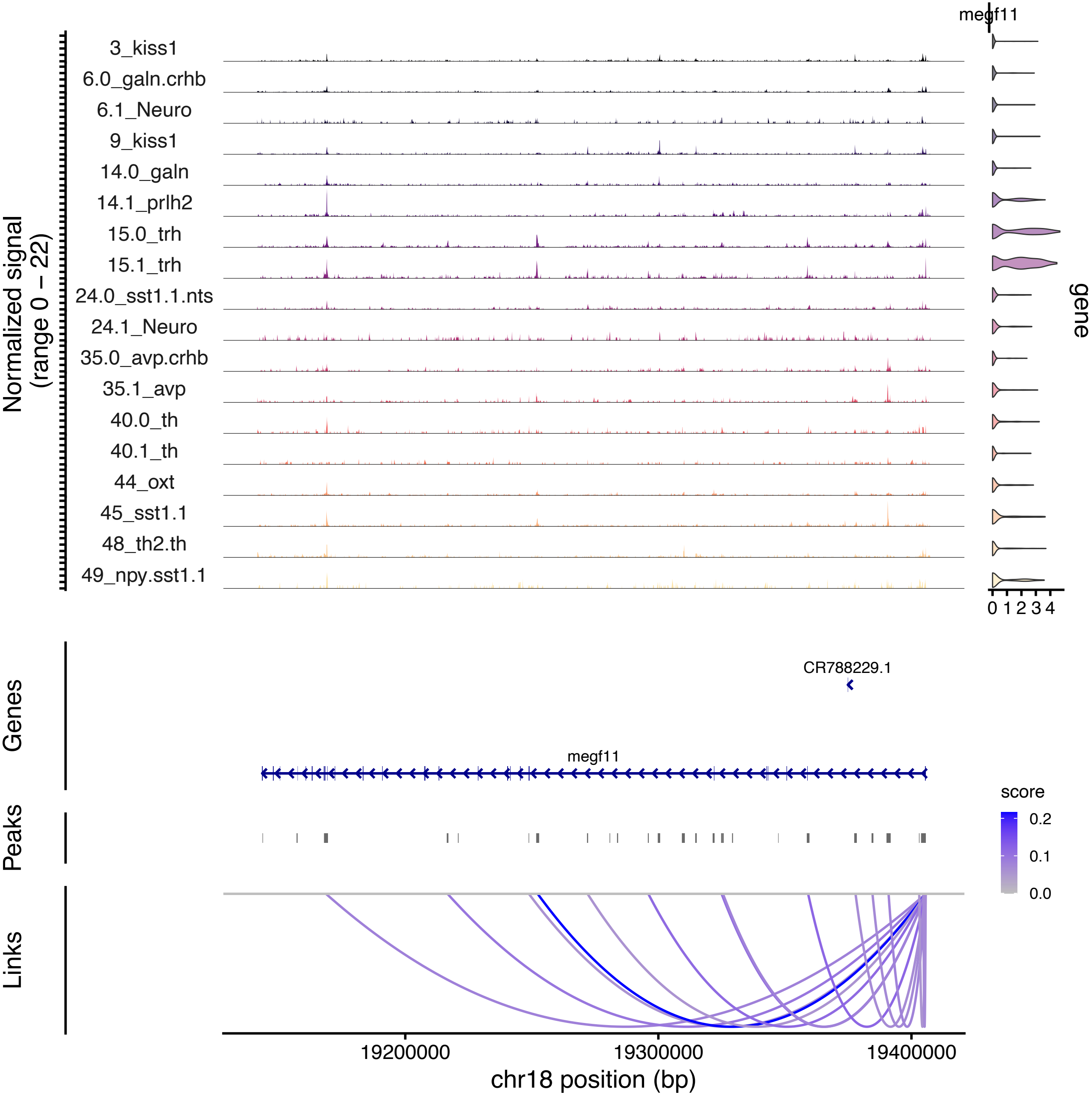

megf11
Normalized signal
(range 0 – 22)
3_kiss1
6.0_galn.crhb
6.1_Neuro
9_kiss1
14.0_galn
14.1_prlh2
15.0_trh
15.1_trh
24.0_sst1.1.nts
24.1_Neuro
35.0_avp.crhb
35.1_avp
40.0_th
40.1_th
44_oxt
45_sst1.1
48_th2.th
49_npy.sst1.1
gene
0 1 2 3 4
Genes
CR788229.1
megf11
Peaks
score
0.2
0.1
0.0
Links
19200000
19300000
19400000
chr18 position (bp)

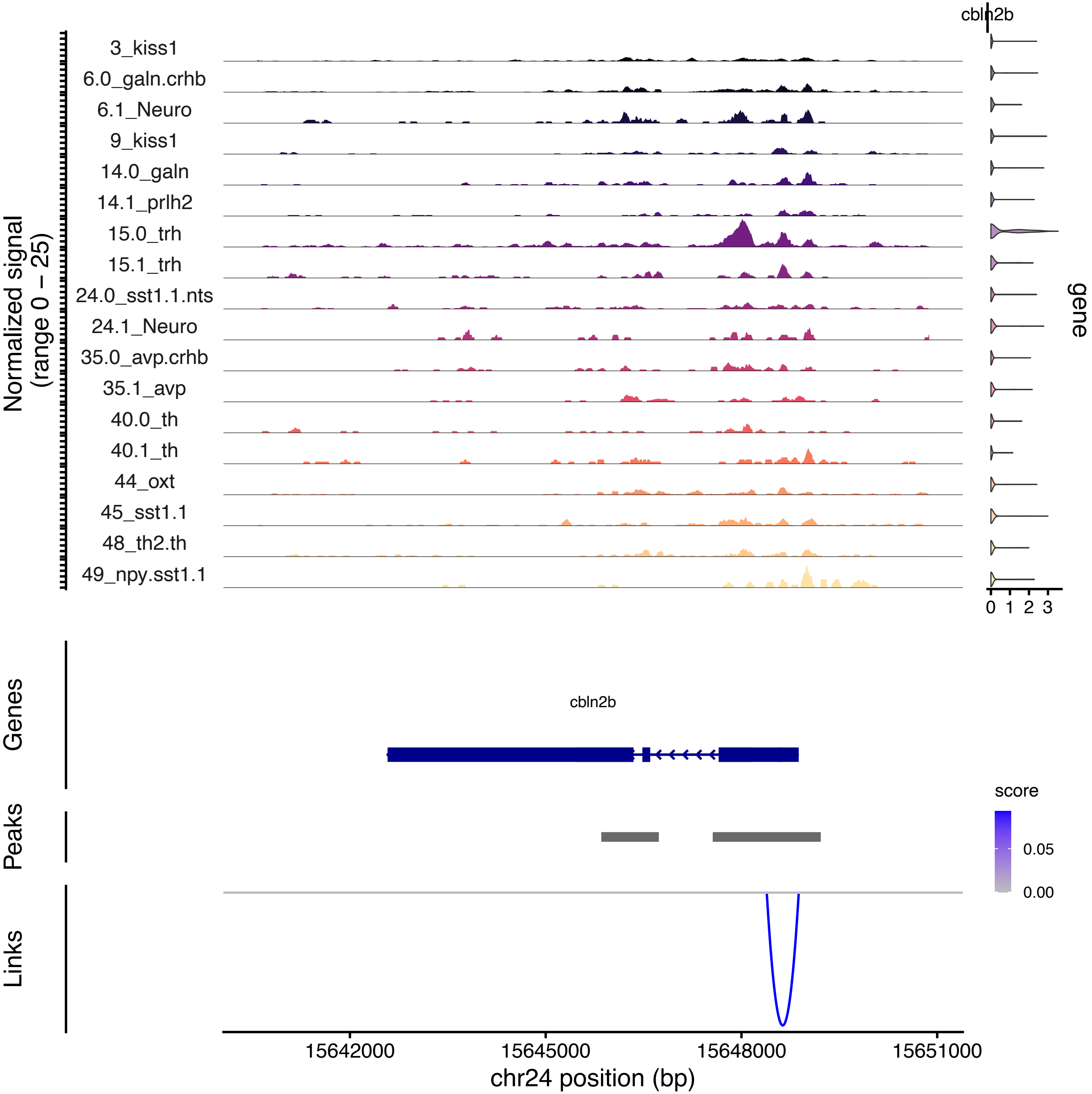

cbln2b
Normalized signal
(range 0 – 25)
3_kiss1
6.0_galn.crhb
6.1_Neuro
9_kiss1
14.0_galn
14.1_prlh2
15.0_trh
15.1_trh
24.0_sst1.1.nts
24.1_Neuro
35.0_avp.crhb
35.1_avp
40.0_th
40.1_th
44_oxt
45_sst1.1
48_th2.th
49_npy.sst1.1
0 1 2 3
gene
Genes
cbln2b
Peaks
score
0.05
0.00
Links
15642000 15645000 15648000 15651000
chr24 position (bp)

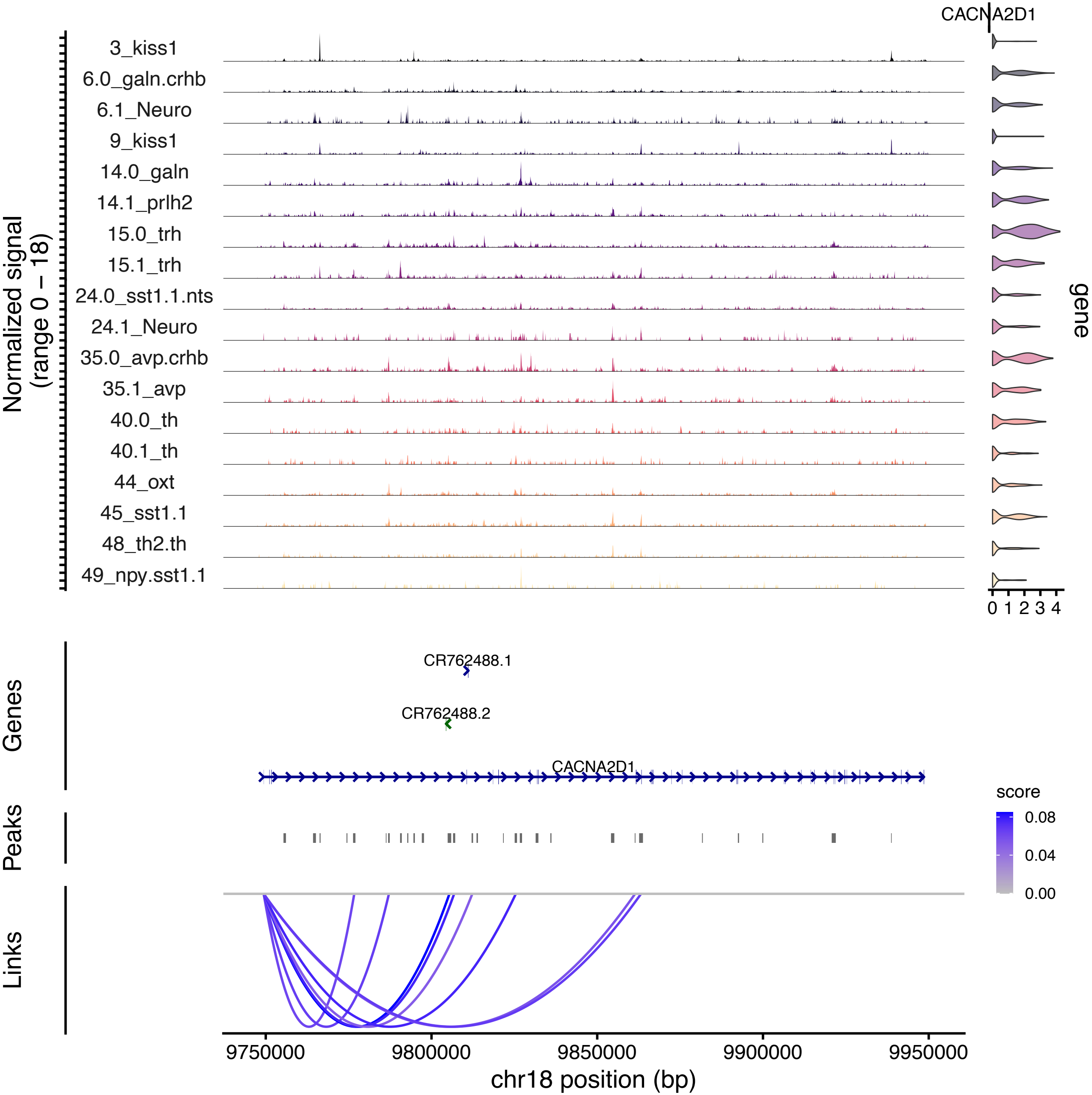

CACNA2D1
Normalized signal
(range 0 – 18)
3_kiss1
6.0_galn.crhb
6.1_Neuro
9_kiss1
14.0_galn
14.1_prlh2
15.0_trh
15.1_trh
24.0_sst1.1.nts
24.1_Neuro
35.0_avp.crhb
35.1_avp
40.0_th
40.1_th
44_oxt
45_sst1.1
48_th2.th
49_npy.sst1.1
gene
0 1 2 3 4
Genes
CR762488.1
CR762488.2
CACNA2D1
Peaks
Links
score
0.08
0.04
0.00
9750000 9800000 9850000 9900000 9950000
chr18 position (bp)

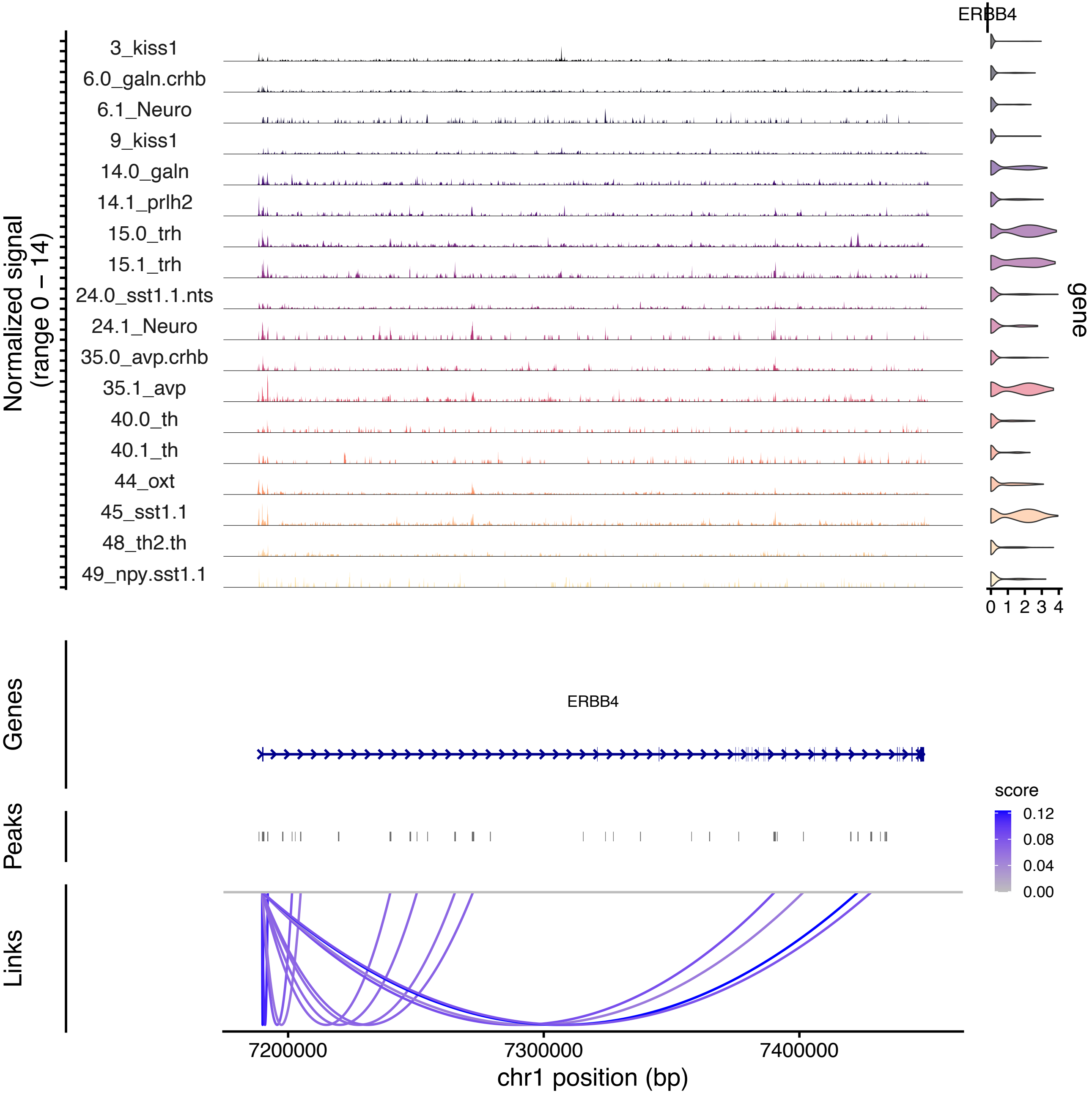

ERBB4
Normalized signal
(range 0 – 14)
3_kiss1
6.0_galn.crhb
6.1_Neuro
9_kiss1
14.0_galn
14.1_prlh2
15.0_trh
15.1_trh
24.0_sst1.1.nts
24.1_Neuro
35.0_avp.crhb
35.1_avp
40.0_th
40.1_th
44_oxt
45_sst1.1
48_th2.th
49_npy.sst1.1
gene
0 1 2 3 4
Genes
ERBB4
Peaks
score
0.12
0.08
0.04
0.00
Links
7200000
7300000
7400000
chr1 position (bp)

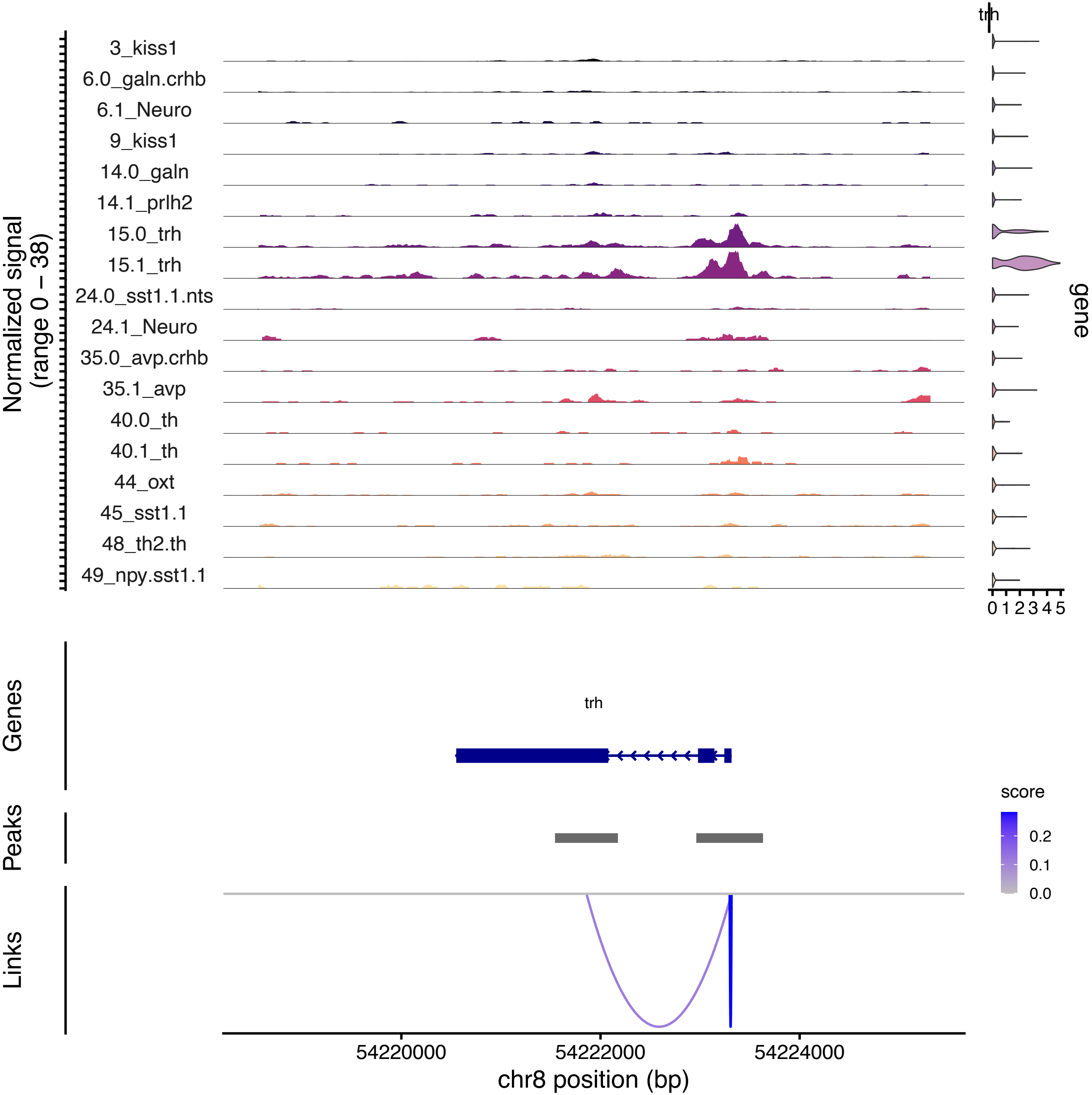

trh
Normalized signal
(range 0 – 38)
3_kiss1
6.0_galn.crhb
6.1_Neuro
9_kiss1
14.0_galn
14.1_prlh2
15.0_trh
15.1_trh
24.0_sst1.1.nts
24.1_Neuro
35.0_avp.crhb
35.1_avp
40.0_th
40.1_th
44_oxt
45_sst1.1
48_th2.th
49_npy.sst1.1
gene
0 1 2 3 4 5
Genes
trh
Peaks
score
0.2
0.1
0.0
Links
54220000 54222000 54224000
chr8 position (bp)

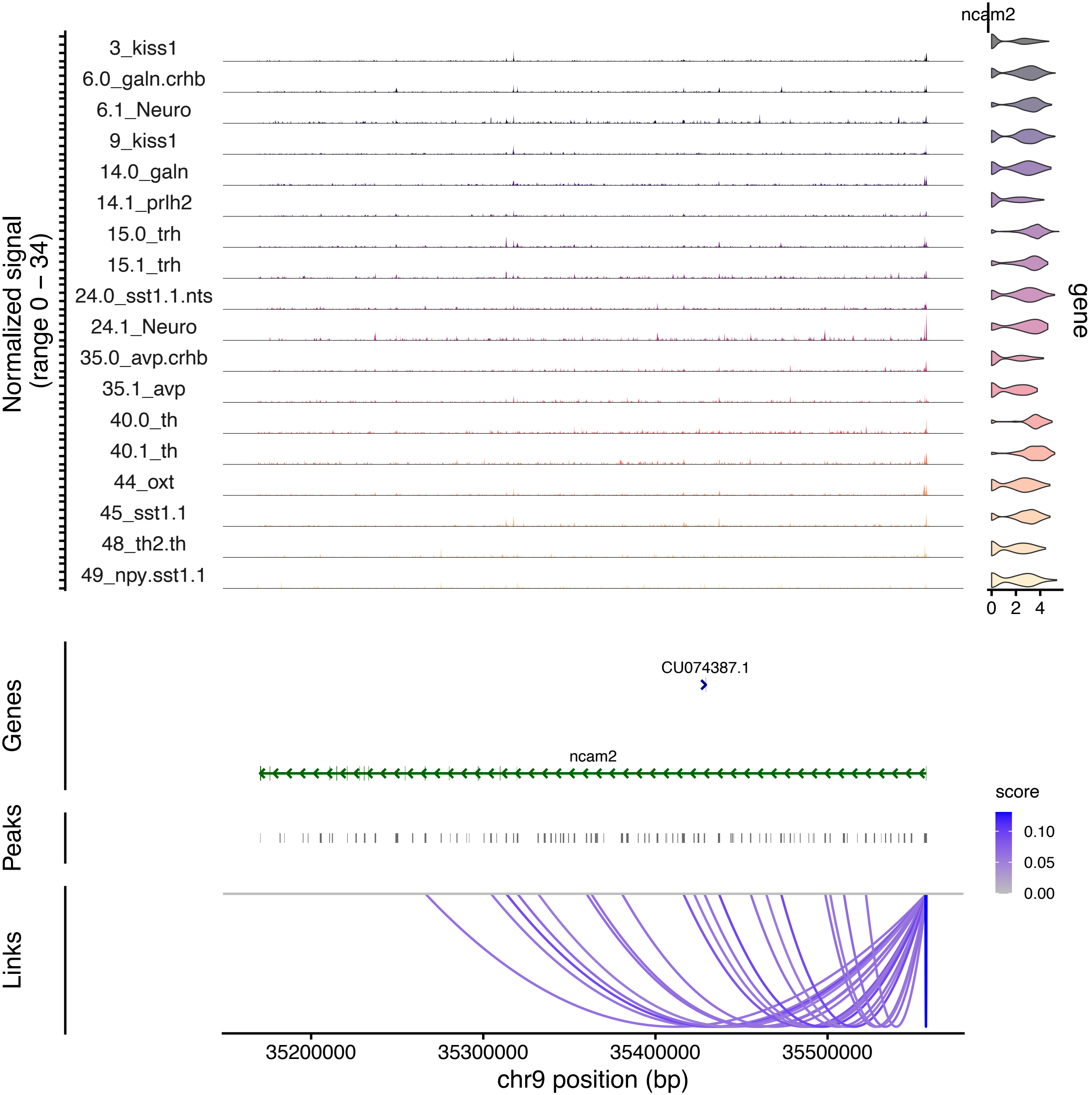

ncam2
Normalized signal
(range 0 – 34)
3_kiss1
6.0_galn.crhb
6.1_Neuro
9_kiss1
14.0_galn
14.1_prlh2
15.0_trh
15.1_trh
24.0_sst1.1.nts
24.1_Neuro
35.0_avp.crhb
35.1_avp
40.0_th
40.1_th
44_oxt
45_sst1.1
48_th2.th
49_npy.sst1.1
gene
0 2 4
Genes
CU074387.1
ncam2
Peaks
score
0.10
0.05
0.00
Links
35200000 35300000 35400000 35500000
chr9 position (bp)

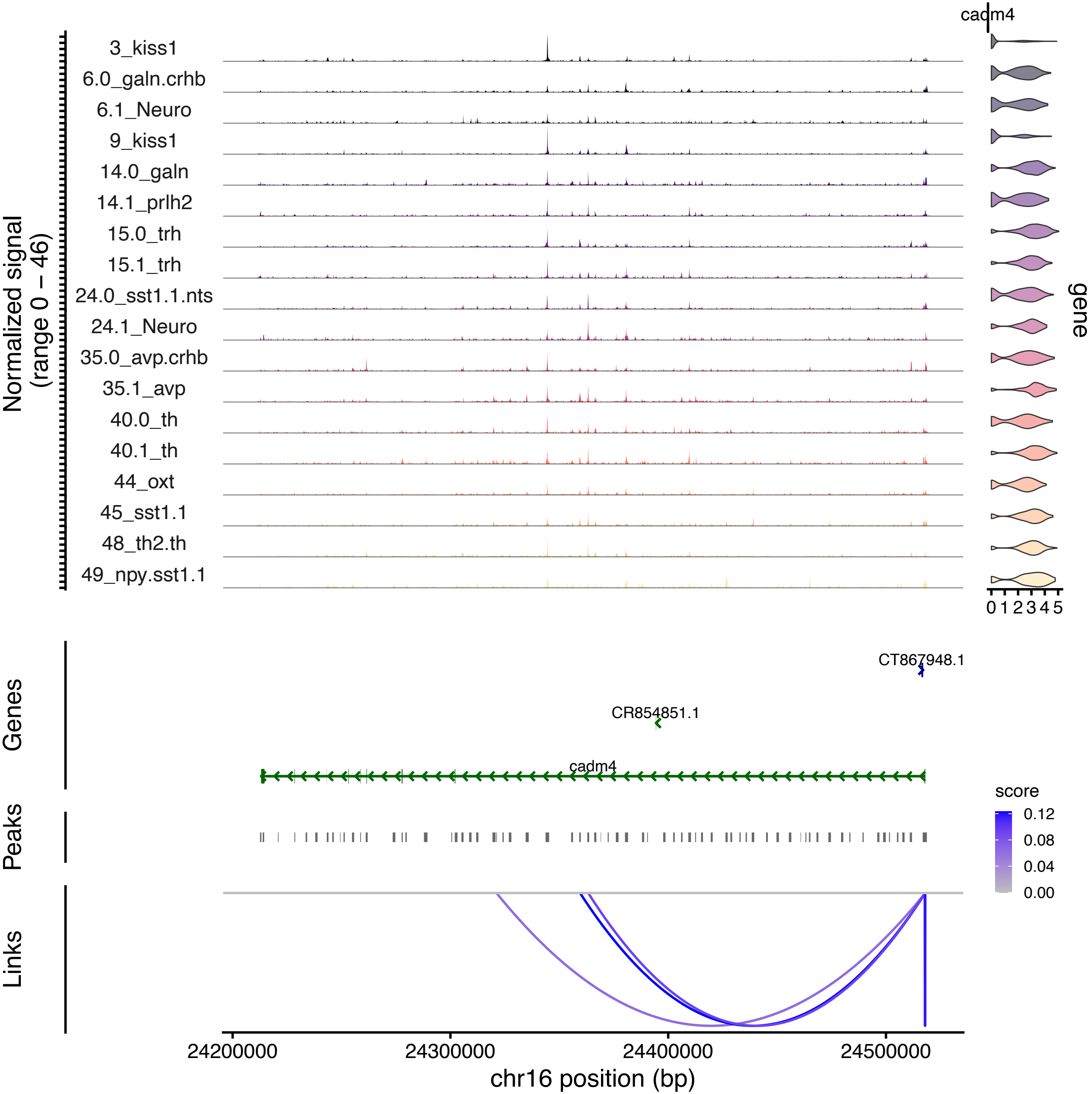

cadm4
Normalized signal
(range 0 – 46)
3_kiss1
6.0_galn.crhb
6.1_Neuro
9_kiss1
14.0_galn
14.1_prlh2
15.0_trh
15.1_trh
24.0_sst1.1.nts
24.1_Neuro
35.0_avp.crhb
35.1_avp
40.0_th
40.1_th
44_oxt
45_sst1.1
48_th2.th
49_npy.sst1.1
gene
0 1 2 3 4 5
Genes
CT867948.1
CR854851.1
cadm4
Peaks
Links
score
0.12
0.08
0.04
0.00
24200000 24300000 24400000 24500000
chr16 position (bp)

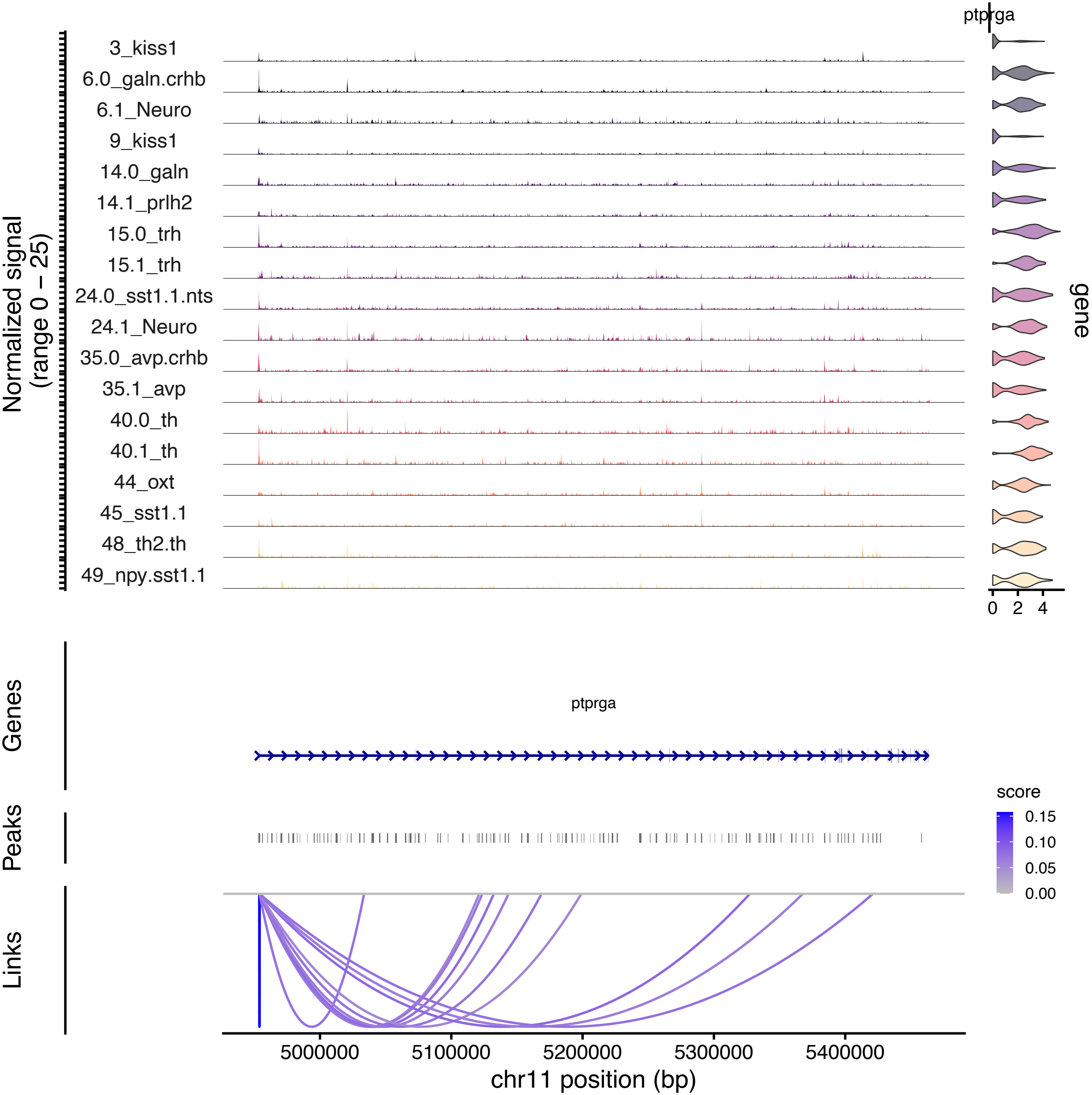

ptprga
Normalized signal
(range 0 – 25)
3_kiss1
6.0_galn.crhb
6.1_Neuro
9_kiss1
14.0_galn
14.1_prlh2
15.0_trh
15.1_trh
24.0_sst1.1.nts
24.1_Neuro
35.0_avp.crhb
35.1_avp
40.0_th
40.1_th
44_oxt
45_sst1.1
48_th2.th
49_npy.sst1.1
gene
0 2 4
Genes
ptprga
Peaks
score
0.15
0.10
0.05
0.00
Links
5000000 5100000 5200000 5300000 5400000
chr11 position (bp)

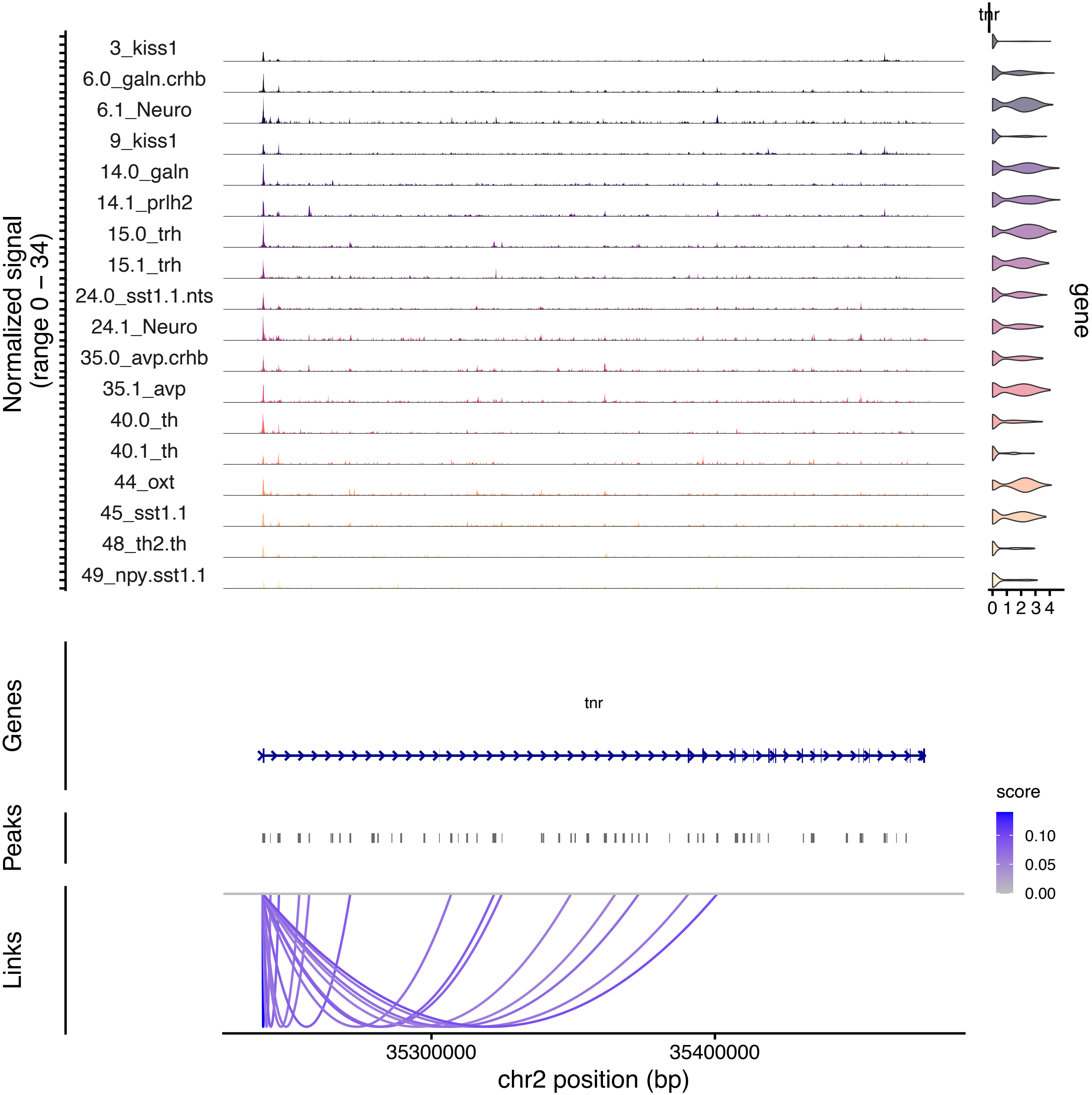

Normalized signal
(range 0 – 34)
3_kiss1
6.0_galn.crhb
6.1_Neuro
9_kiss1
14.0_galn
14.1_prlh2
15.0_trh
15.1_trh
24.0_sst1.1.nts
24.1_Neuro
35.0_avp.crhb
35.1_avp
40.0_th
40.1_th
44_oxt
45_sst1.1
48_th2.th
49_npy.sst1.1
tnr
0 1 2 3 4
gene
Genes
tnr
Peaks
Links
score
0.10
0.05
0.00
35300000
35400000
chr2 position (bp)

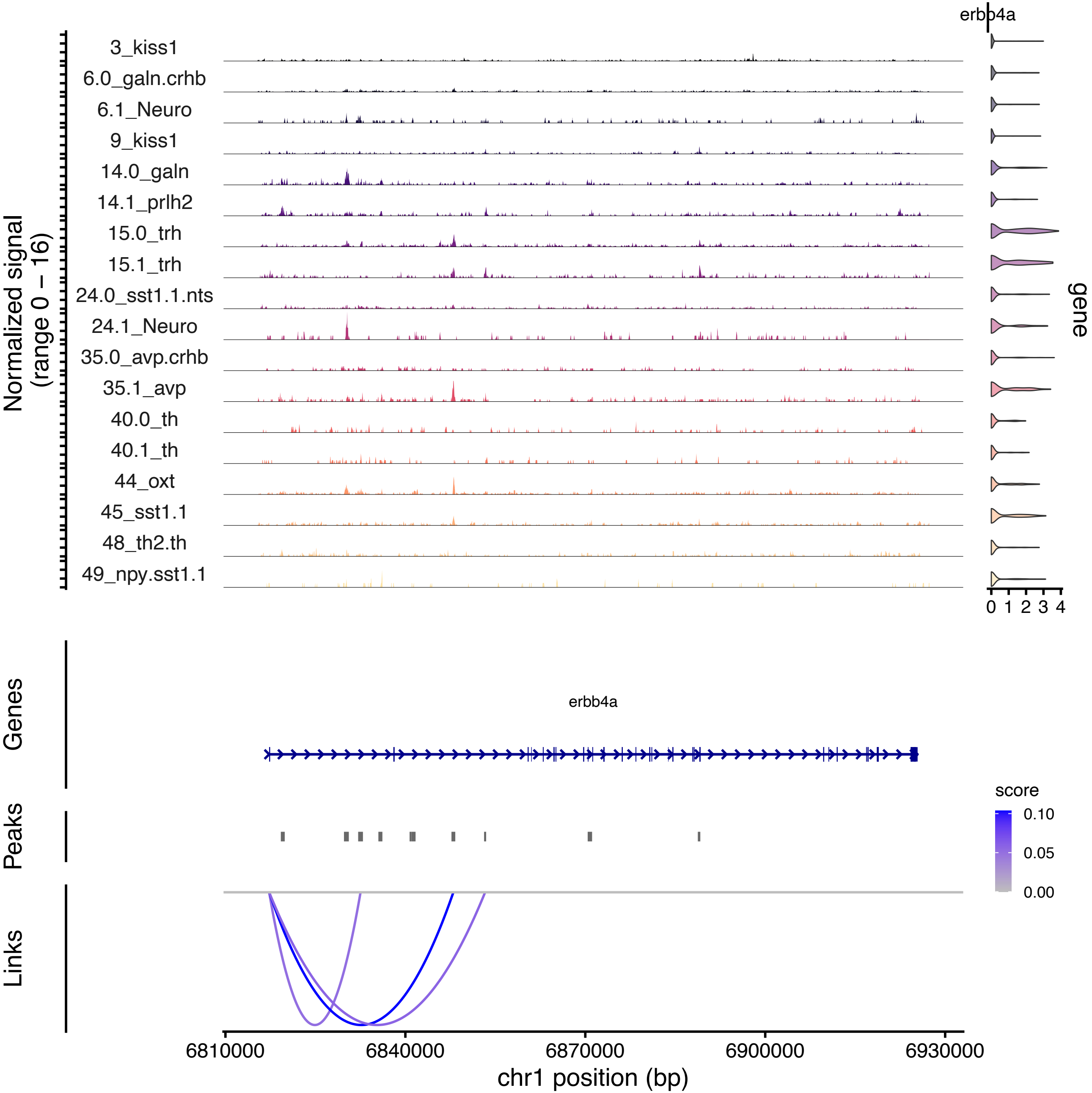

erbb4a
Normalized signal
(range 0 – 16)
3_kiss1
6.0_galn.crhb
6.1_Neuro
9_kiss1
14.0_galn
14.1_prlh2
15.0_trh
15.1_trh
24.0_sst1.1.nts
24.1_Neuro
35.0_avp.crhb
35.1_avp
40.0_th
40.1_th
44_oxt
45_sst1.1
48_th2.th
49_npy.sst1.1
gene
0 1 2 3 4
Genes
erbb4a
Peaks
score
0.10
0.05
0.00
Links
6810000 6840000 6870000 6900000 6930000
chr1 position (bp)

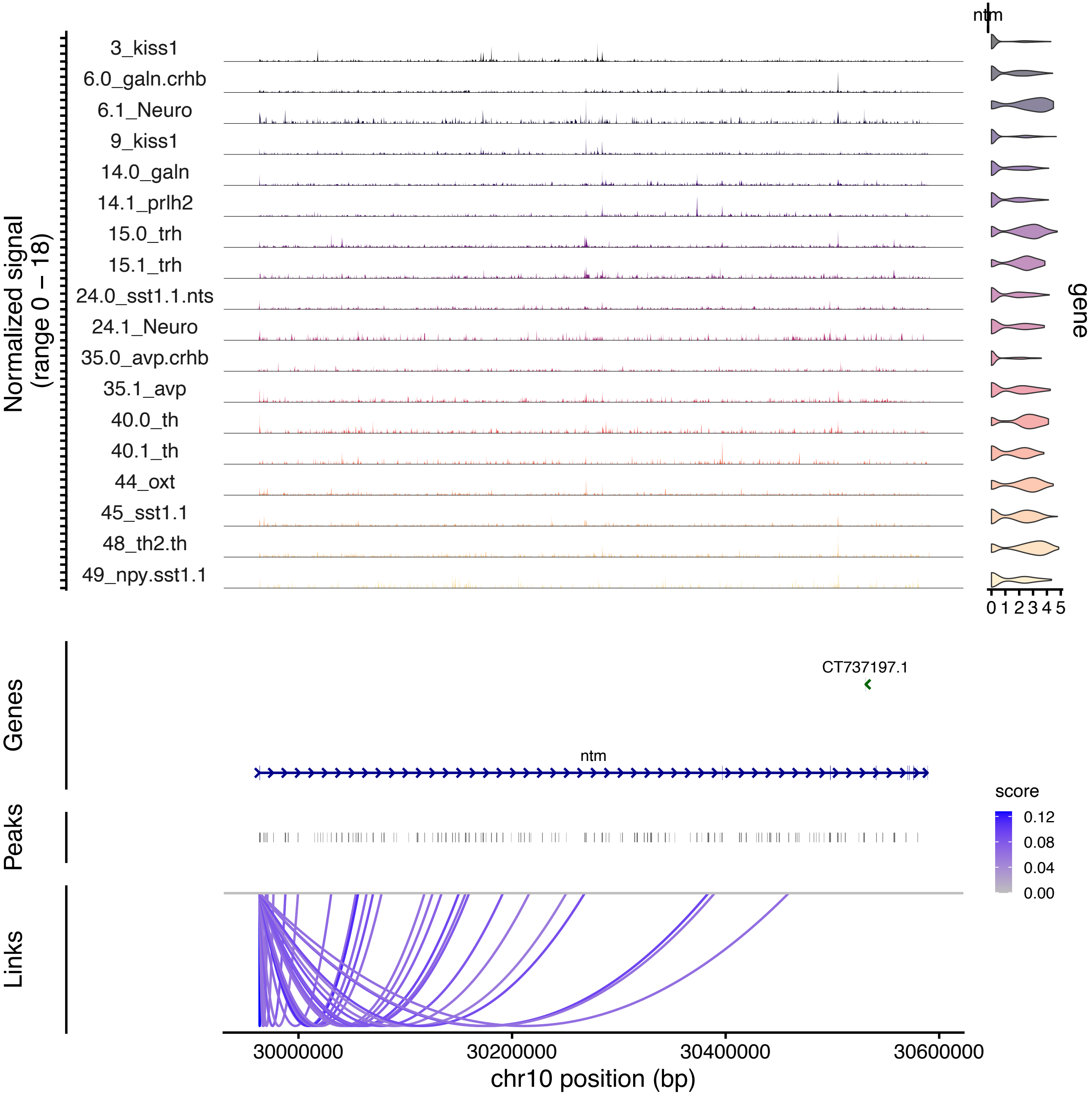

Normalized signal
(range 0 – 18)
3_kiss1
6.0_galn.crhb
6.1_Neuro
9_kiss1
14.0_galn
14.1_prlh2
15.0_trh
15.1_trh
24.0_sst1.1.nts
24.1_Neuro
35.0_avp.crhb
35.1_avp
40.0_th
40.1_th
44_oxt
45_sst1.1
48_th2.th
49_npy.sst1.1
ntm
gene
0 1 2 3 4 5
Genes
CT737197.1
ntm
Peaks
Links
score
0.12
0.08
0.04
0.00
30000000
30200000
30400000
30600000
chr10 position (bp)

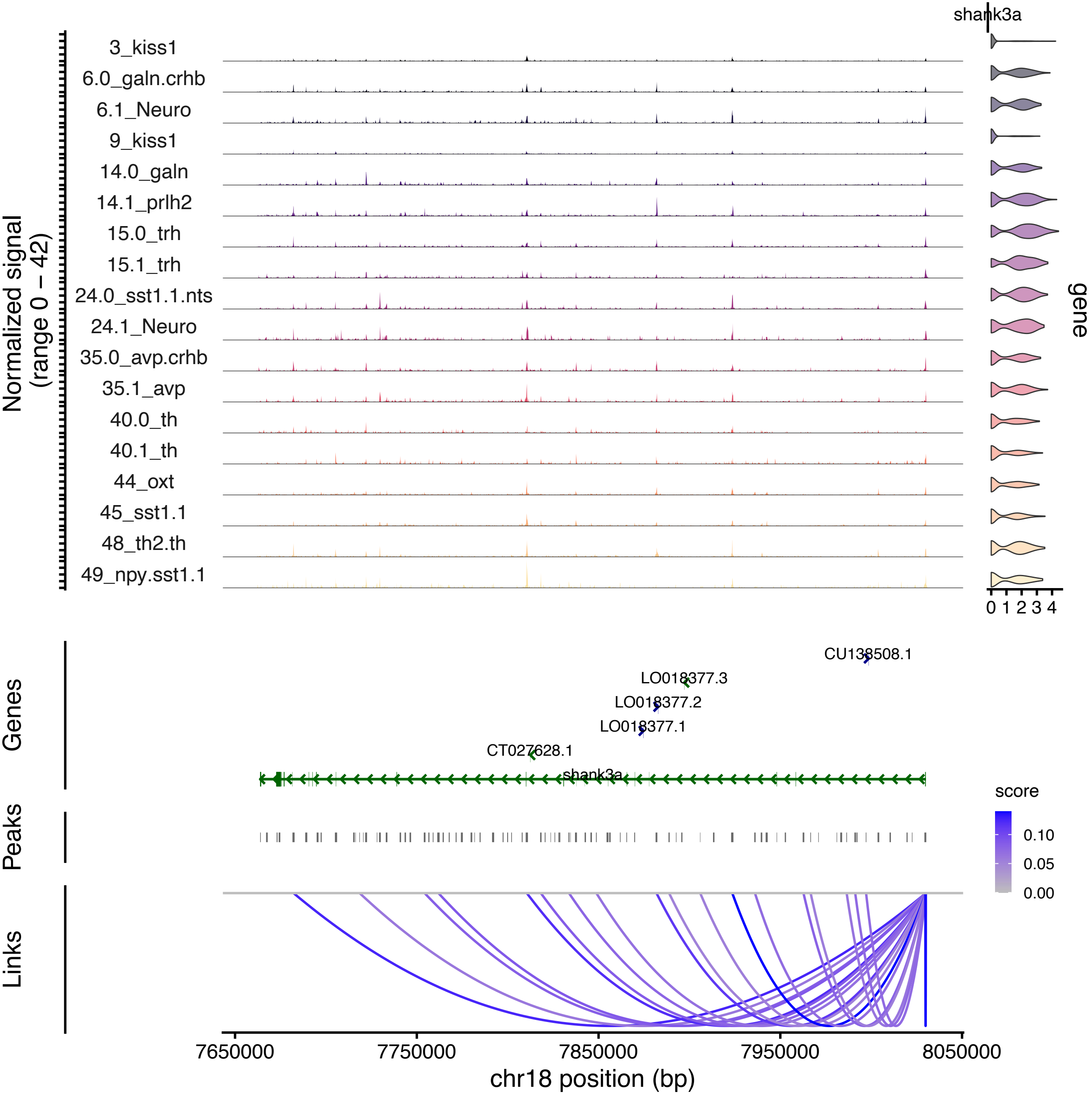

shank3a
Normalized signal
(range 0 – 42)
3_kiss1
6.0_galn.crhb
6.1_Neuro
9_kiss1
14.0_galn
14.1_prlh2
15.0_trh
15.1_trh
24.0_sst1.1.nts
24.1_Neuro
35.0_avp.crhb
35.1_avp
40.0_th
40.1_th
44_oxt
45_sst1.1
48_th2.th
49_npy.sst1.1
gene
0 1 2 3 4
Genes
CU138508.1
LO018377.3
LO018377.2
LO018377.1
CT027628.1
shank3a
Peaks
score
0.10
0.05
0.00
Links
7650000
7750000
7850000
7950000
8050000
chr18 position (bp)

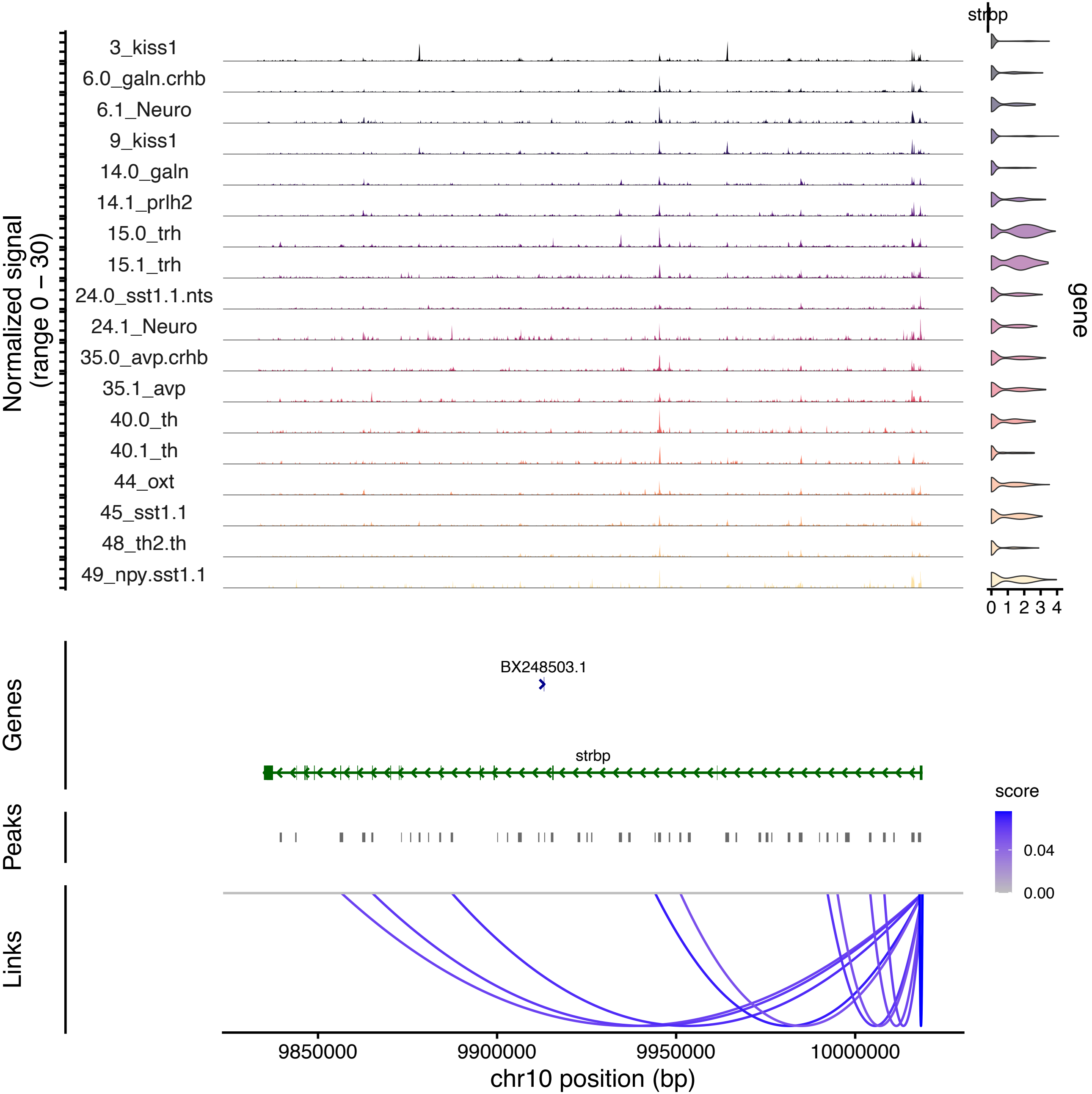

strbp
Normalized signal
(range 0 – 30)
3_kiss1
6.0_galn.crhb
6.1_Neuro
9_kiss1
14.0_galn
14.1_prlh2
15.0_trh
15.1_trh
24.0_sst1.1.nts
24.1_Neuro
35.0_avp.crhb
35.1_avp
40.0_th
40.1_th
44_oxt
45_sst1.1
48_th2.th
49_npy.sst1.1
gene
0 1 2 3 4
Genes
BX248503.1
strbp
Peaks
Links
score
0.04
0.00
9850000 9900000 9950000 10000000
chr10 position (bp)

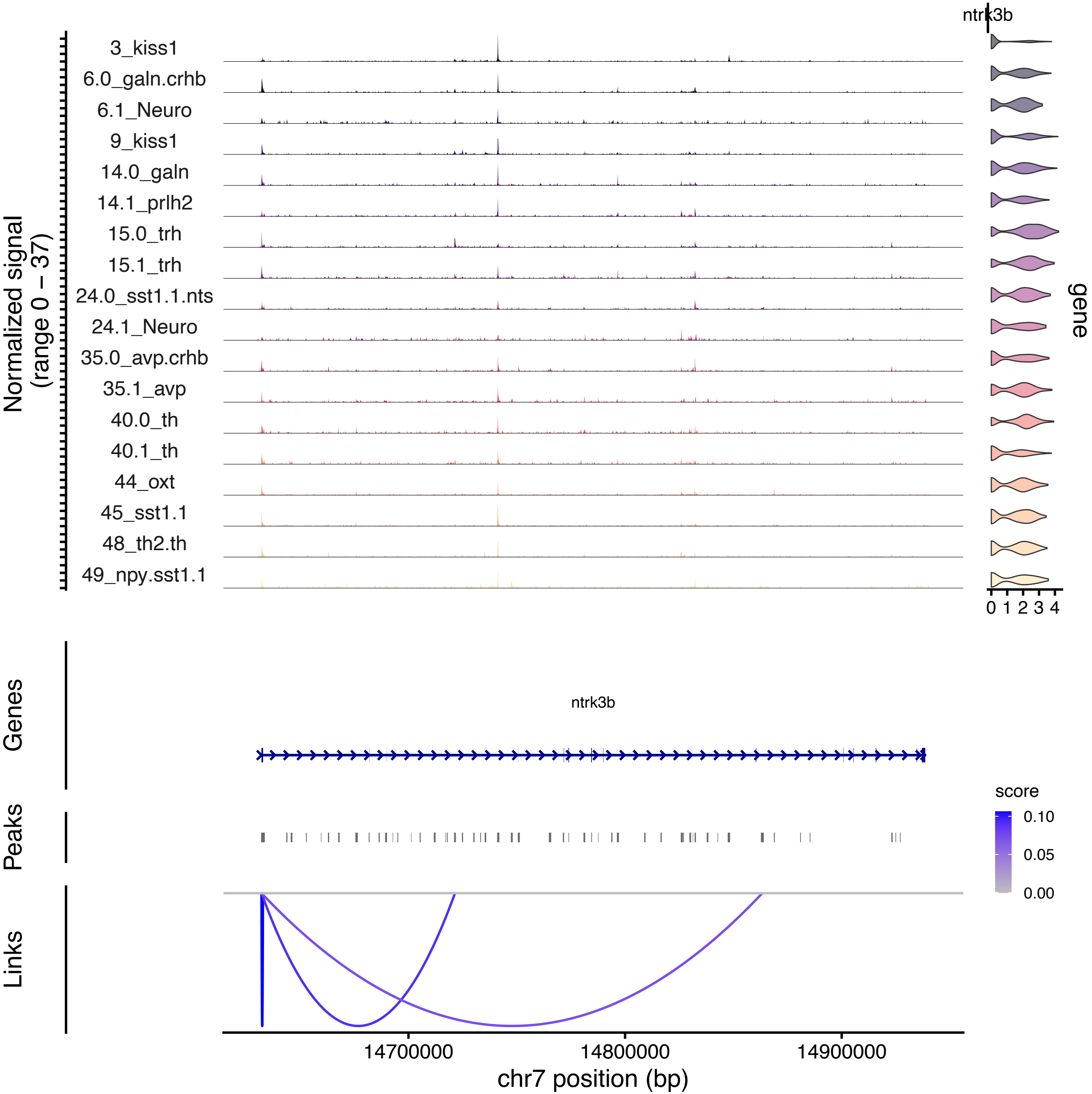

ntrk3b
Normalized signal
(range 0 – 37)
3_kiss1
6.0_galn.crhb
6.1_Neuro
9_kiss1
14.0_galn
14.1_prlh2
15.0_trh
15.1_trh
24.0_sst1.1.nts
24.1_Neuro
35.0_avp.crhb
35.1_avp
40.0_th
40.1_th
44_oxt
45_sst1.1
48_th2.th
49_npy.sst1.1
gene
0 1 2 3 4
Genes
ntrk3b
Peaks
score
0.10
0.05
0.00
Links
14700000
14800000
14900000
chr7 position (bp)

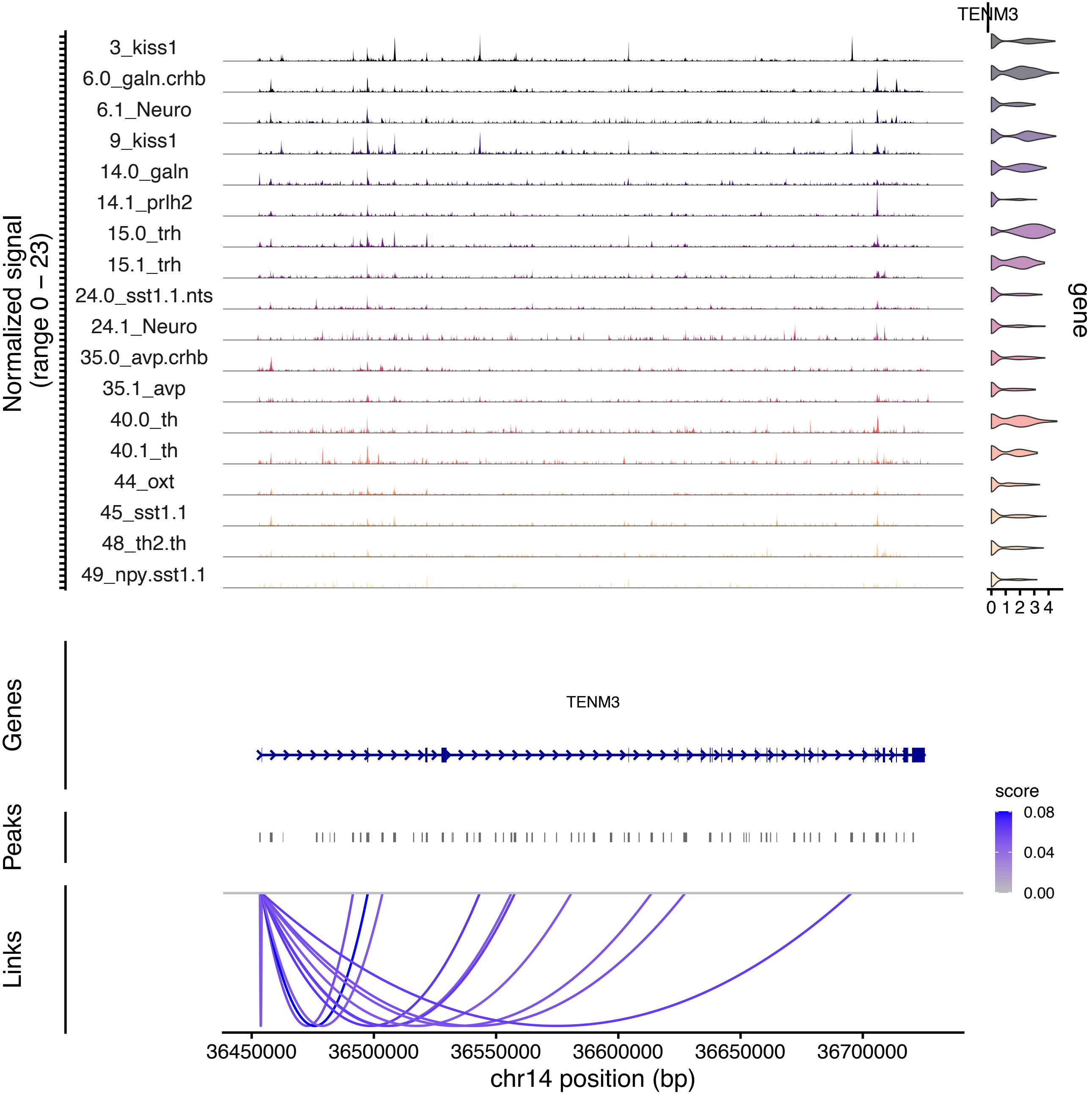

TENM3
Normalized signal
(range 0 – 23)
3_kiss1
6.0_galn.crhb
6.1_Neuro
9_kiss1
14.0_galn
14.1_prlh2
15.0_trh
15.1_trh
24.0_sst1.1.nts
24.1_Neuro
35.0_avp.crhb
35.1_avp
40.0_th
40.1_th
44_oxt
45_sst1.1
48_th2.th
49_npy.sst1.1
gene
0 1 2 3 4
Genes
TENM3
Peaks
score
0.08
0.04
0.00
Links
36450000 36500000 36550000 36600000 36650000 36700000
chr14 position (bp)

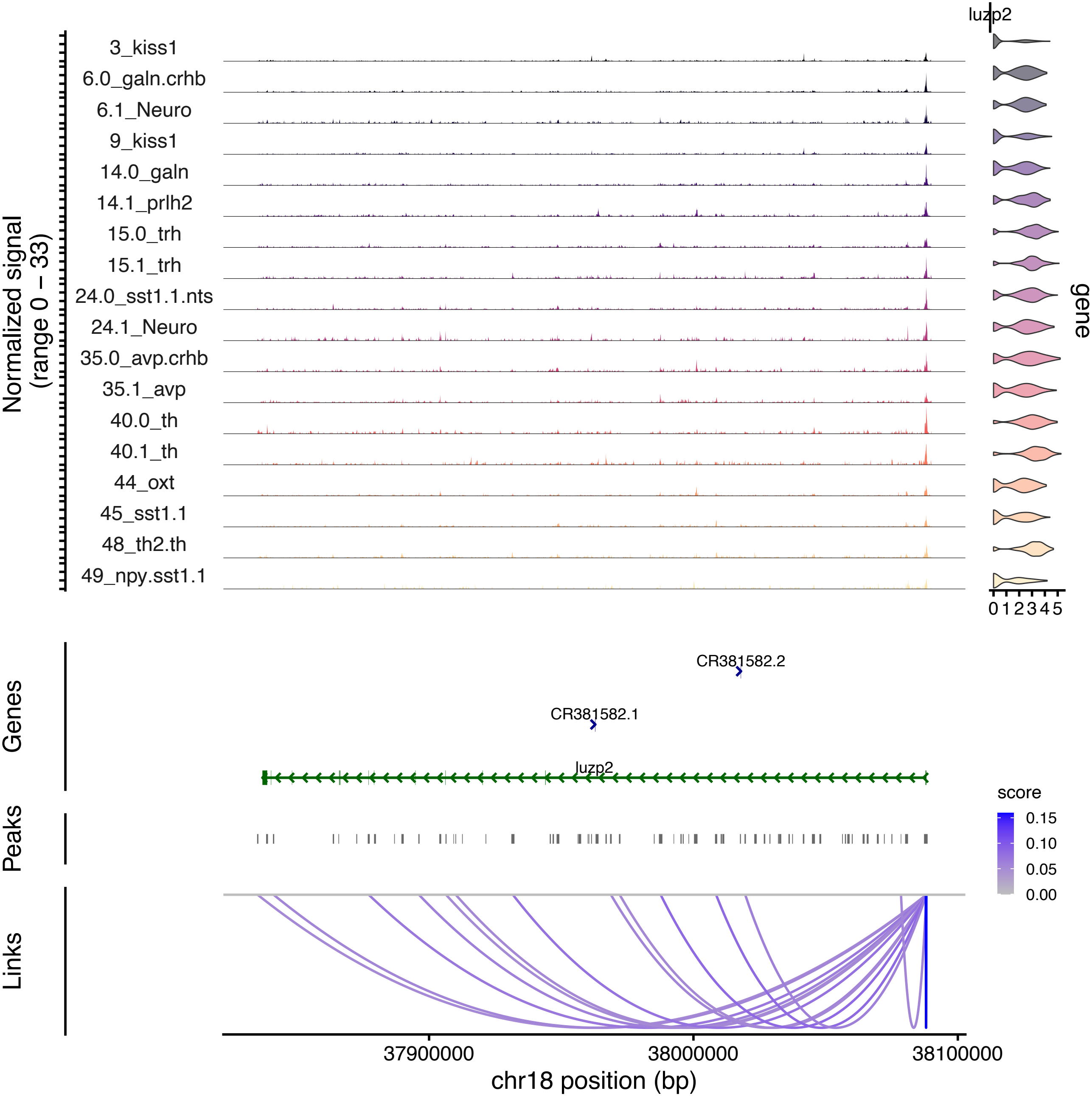


Normalized signal
(range 0 – 33)
3_kiss1
6.0_galn.crhb
6.1_Neuro
9_kiss1
14.0_galn
14.1_prlh2
15.0_trh
15.1_trh
24.0_sst1.1.nts
24.1_Neuro
35.0_avp.crhb
35.1_avp
40.0_th
40.1_th
44_oxt
45_sst1.1
48_th2.th
49_npy.sst1.1
luzp2
gene
0 1 2 3 4 5
Genes
CR381582.2
CR381582.1
luzp2
Peaks
Links
score
0.15
0.10
0.05
0.00
37900000
38000000
38100000
chr18 position (bp)

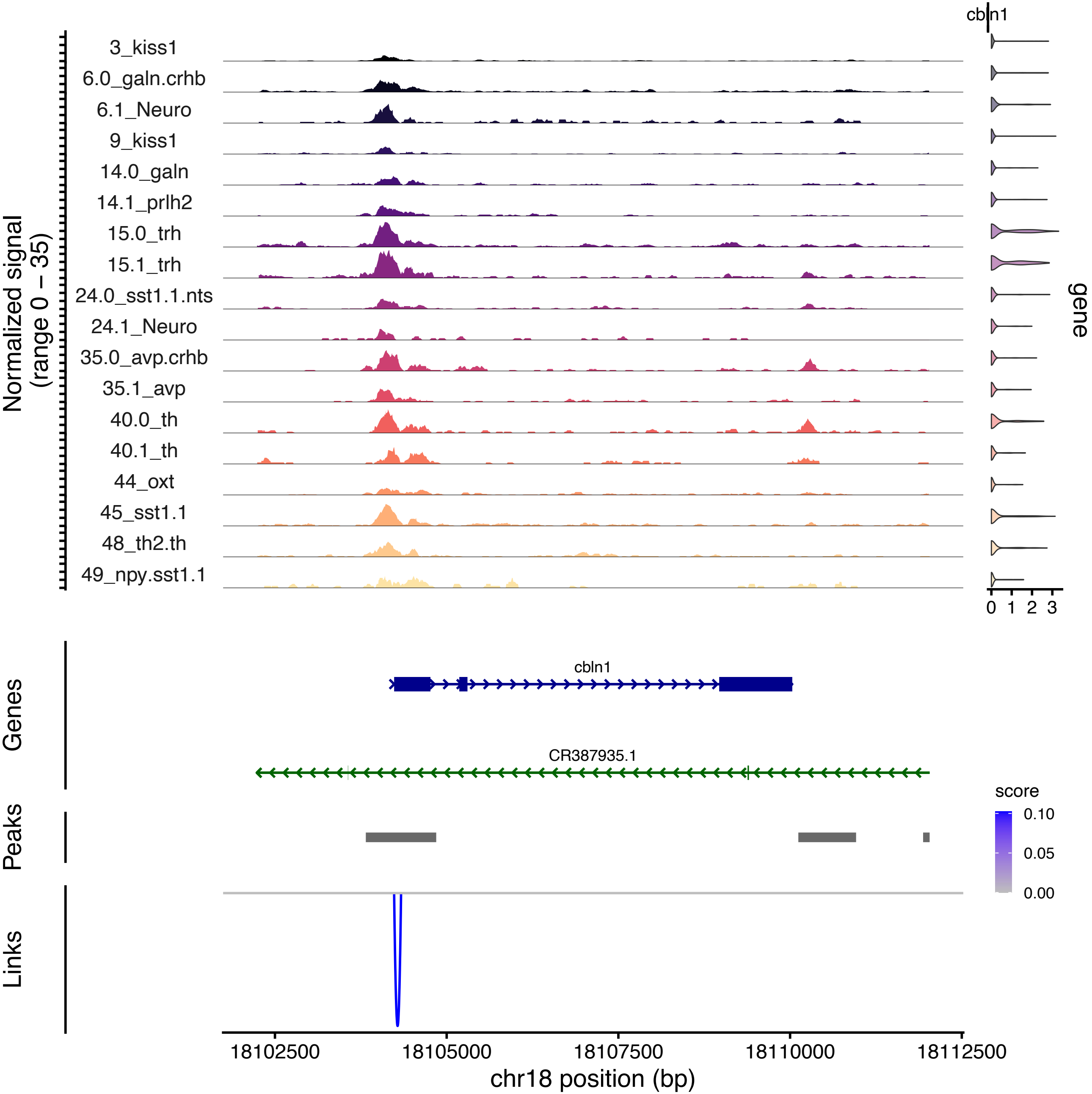

cbln1
Normalized signal
(range 0 – 35)
3_kiss1
6.0_galn.crhb
6.1_Neuro
9_kiss1
14.0_galn
14.1_prlh2
15.0_trh
15.1_trh
24.0_sst1.1.nts
24.1_Neuro
35.0_avp.crhb
35.1_avp
40.0_th
40.1_th
44_oxt
45_sst1.1
48_th2.th
49_npy.sst1.1
gene
0 1 2 3
Genes
cbln1
CR387935.1
Peaks
score
0.10
0.05
0.00
Links
18102500 18105000 18107500 18110000 18112500
chr18 position (bp)

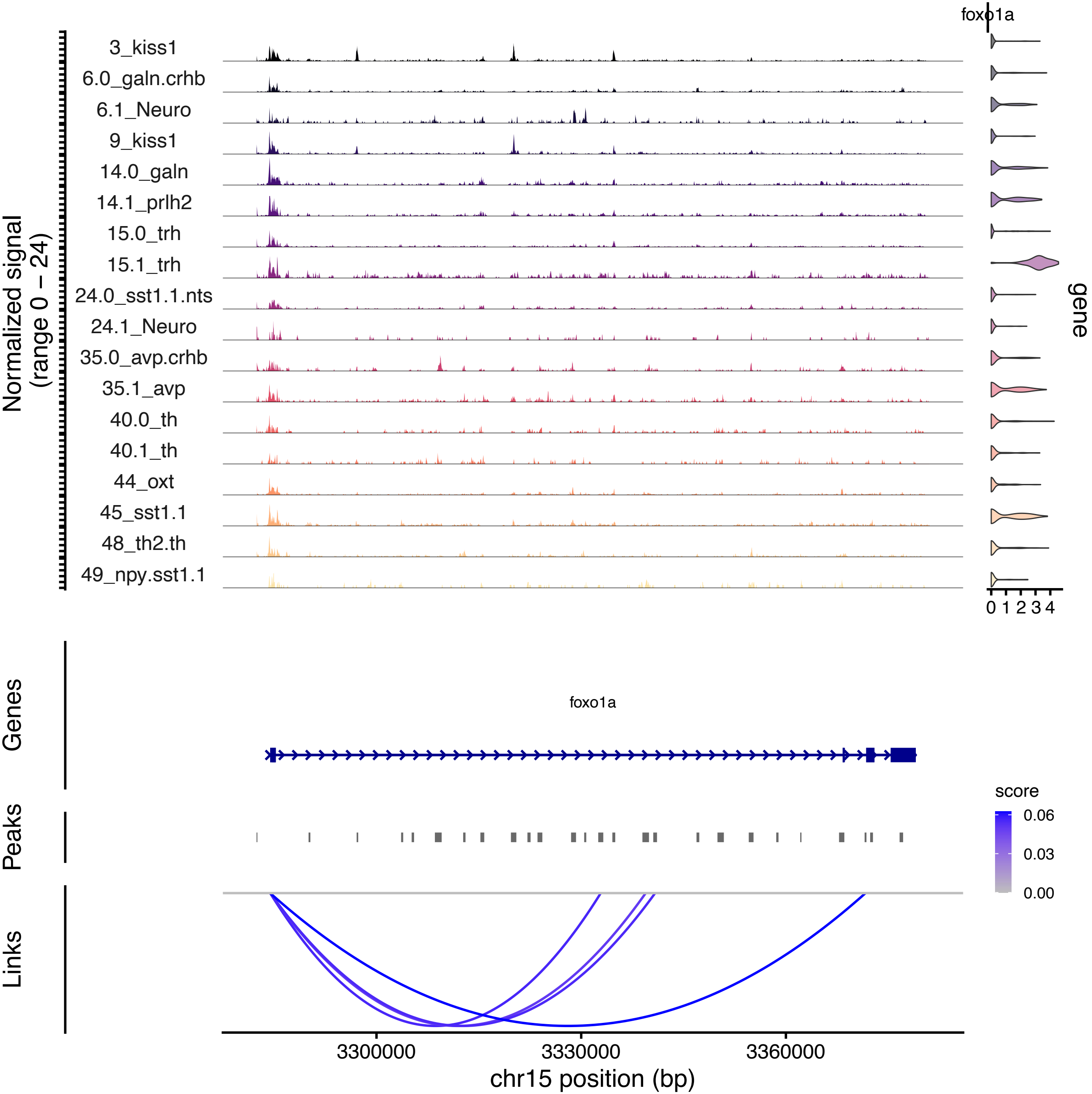

foxo1a
Normalized signal
(range 0 – 24)
3_kiss1
6.0_galn.crhb
6.1_Neuro
9_kiss1
14.0_galn
14.1_prlh2
15.0_trh
15.1_trh
24.0_sst1.1.nts
24.1_Neuro
35.0_avp.crhb
35.1_avp
40.0_th
40.1_th
44_oxt
45_sst1.1
48_th2.th
49_npy.sst1.1
gene
0 1 2 3 4
Genes
foxo1a
Peaks
score
0.06
0.03
0.00
Links
3300000
3330000
3360000
chr15 position (bp)

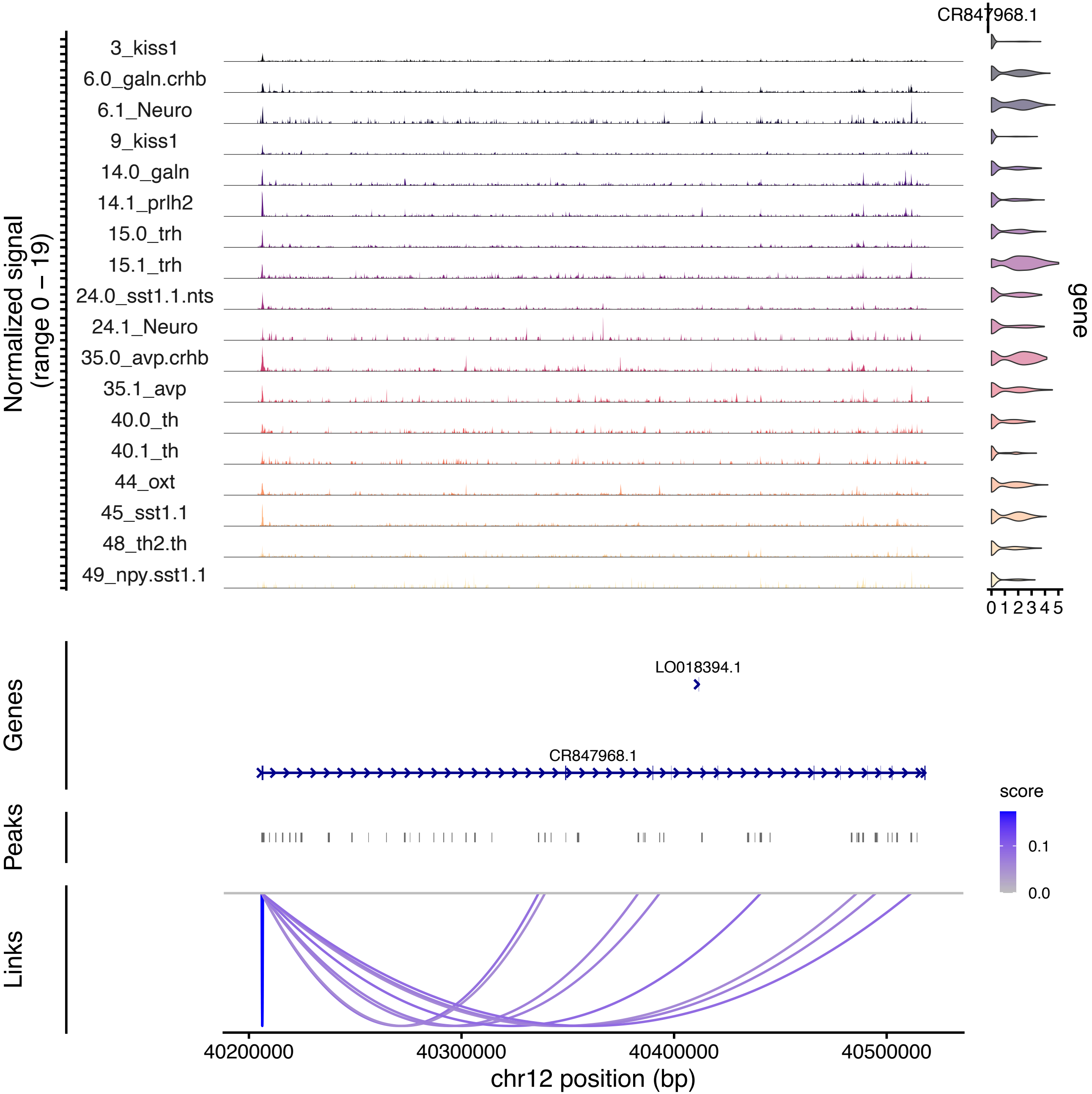

CR847968.1
Normalized signal
(range 0 – 19)
3_kiss1
6.0_galn.crhb
6.1_Neuro
9_kiss1
14.0_galn
14.1_prlh2
15.0_trh
15.1_trh
24.0_sst1.1.nts
24.1_Neuro
35.0_avp.crhb
35.1_avp
40.0_th
40.1_th
44_oxt
45_sst1.1
48_th2.th
49_npy.sst1.1
gene
0 1 2 3 4 5
Genes
LO018394.1
CR847968.1
Peaks
Links
score
0.1
0.0
40200000 40300000 40400000 40500000
chr12 position (bp)

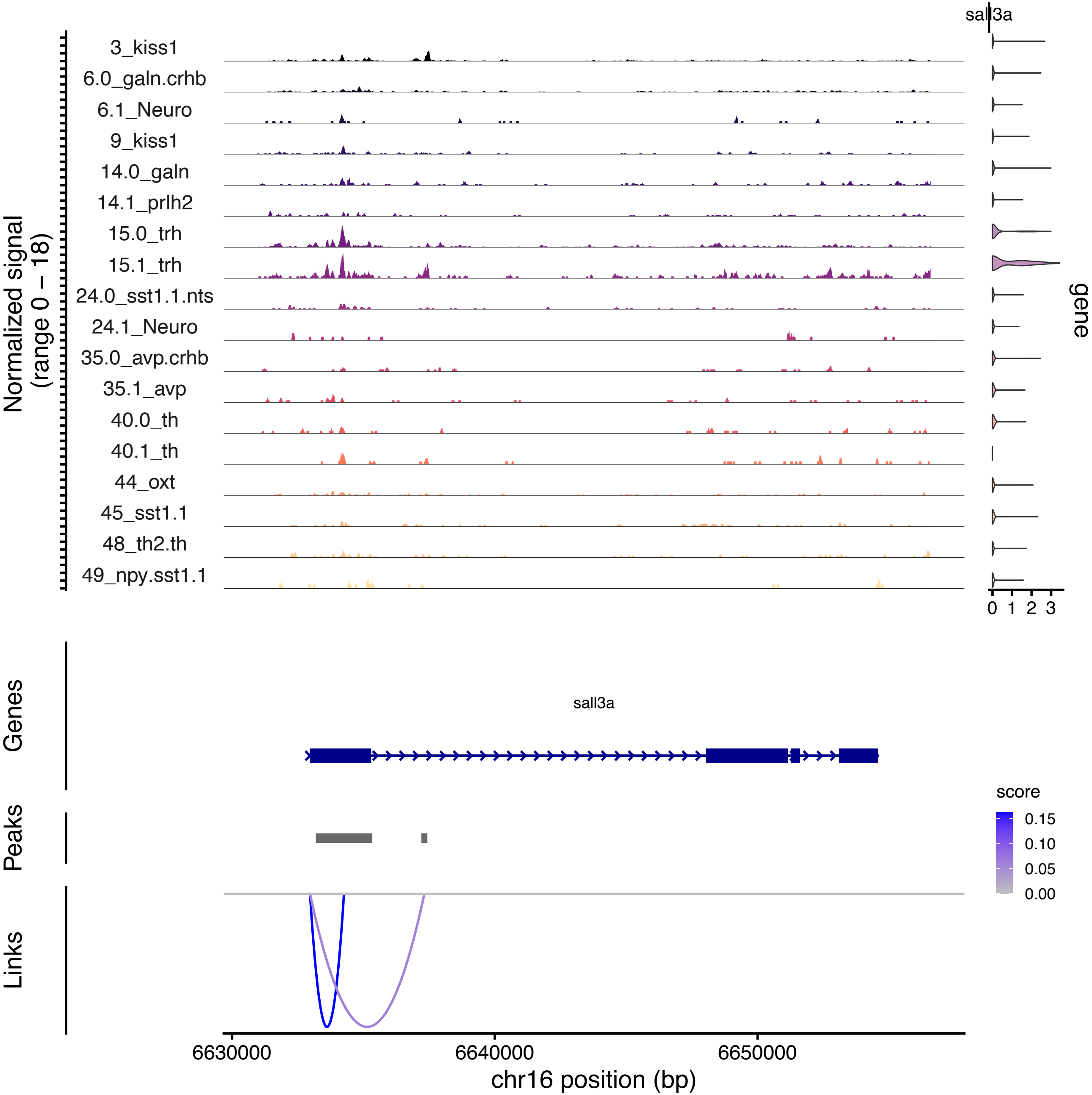

sall3a
Normalized signal
(range 0 – 18)
3_kiss1
6.0_galn.crhb
6.1_Neuro
9_kiss1
14.0_galn
14.1_prlh2
15.0_trh
15.1_trh
24.0_sst1.1.nts
24.1_Neuro
35.0_avp.crhb
35.1_avp
40.0_th
40.1_th
44_oxt
45_sst1.1
48_th2.th
49_npy.sst1.1
gene
0 1 2 3
Genes
sall3a
Peaks
score
0.15
0.10
0.05
0.00
Links
6630000
6640000
6650000
chr16 position (bp)

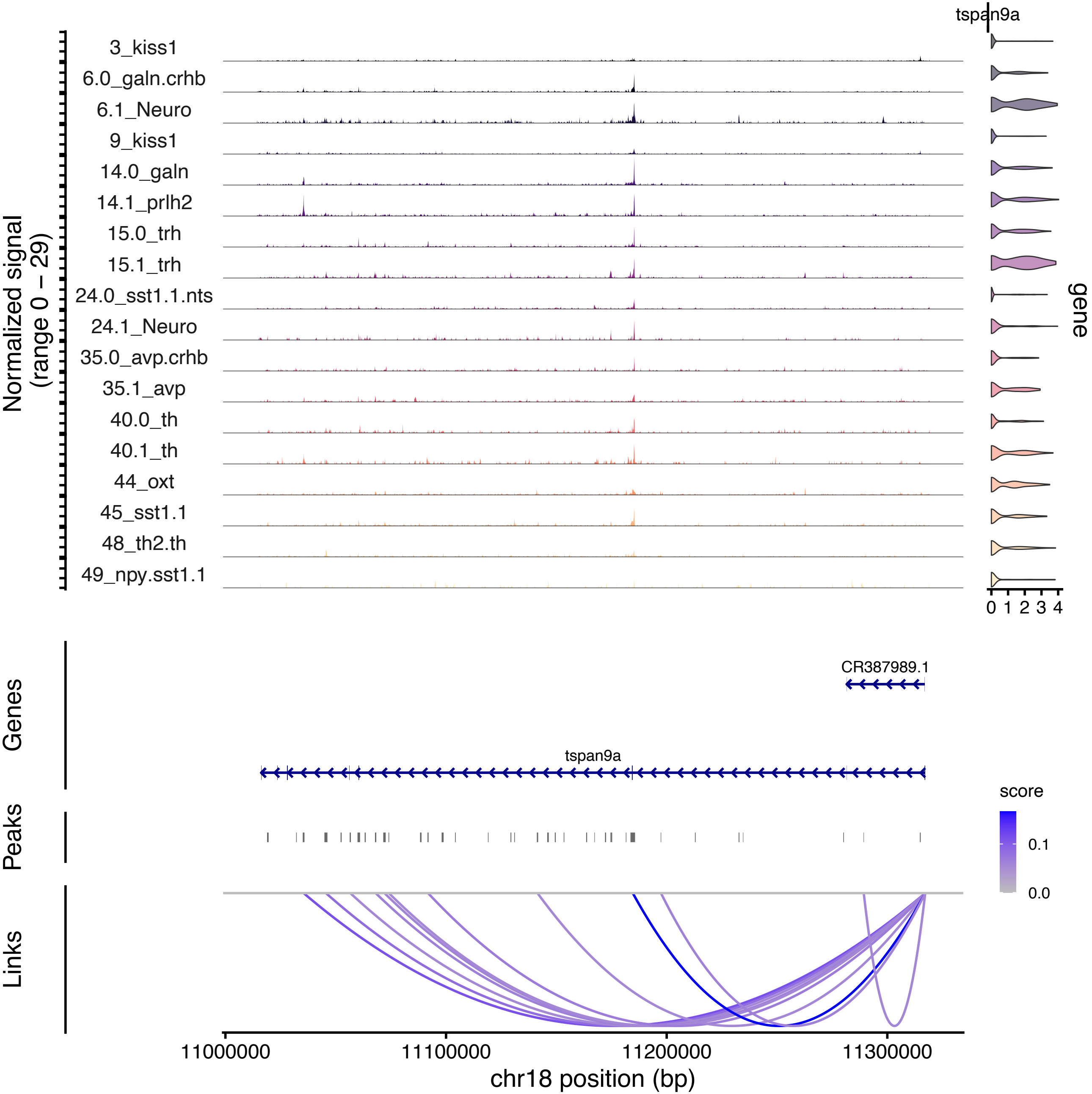

tspan9a
Normalized signal
(range 0 – 29)
3_kiss1
6.0_galn.crhb
6.1_Neuro
9_kiss1
14.0_galn
14.1_prlh2
15.0_trh
15.1_trh
24.0_sst1.1.nts
24.1_Neuro
35.0_avp.crhb
35.1_avp
40.0_th
40.1_th
44_oxt
45_sst1.1
48_th2.th
49_npy.sst1.1
gene
0 1 2 3 4
Genes
CR387989.1
tspan9a
Peaks
score
0.1
0.0
Links
11000000
11100000
11200000
11300000
chr18 position (bp)

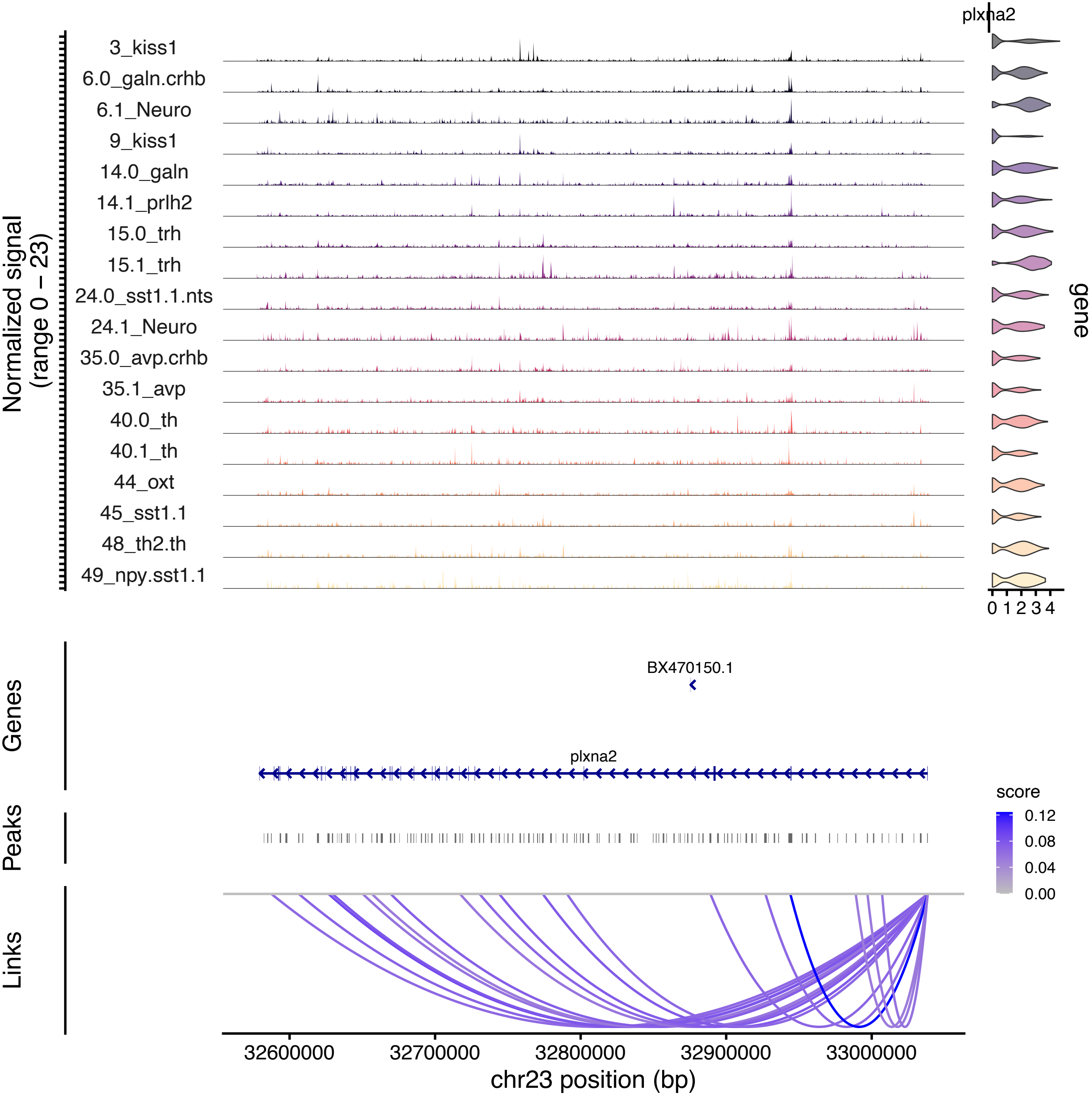

plxna2
Normalized signal
(range 0 – 23)
3_kiss1
6.0_galn.crhb
6.1_Neuro
9_kiss1
14.0_galn
14.1_prlh2
15.0_trh
15.1_trh
24.0_sst1.1.nts
24.1_Neuro
35.0_avp.crhb
35.1_avp
40.0_th
40.1_th
44_oxt
45_sst1.1
48_th2.th
49_npy.sst1.1
gene
0 1 2 3 4
Genes
BX470150.1
plxna2
Peaks
score
0.12
0.08
0.04
0.00
Links
32600000
32700000
32800000
32900000
33000000
chr23 position (bp)

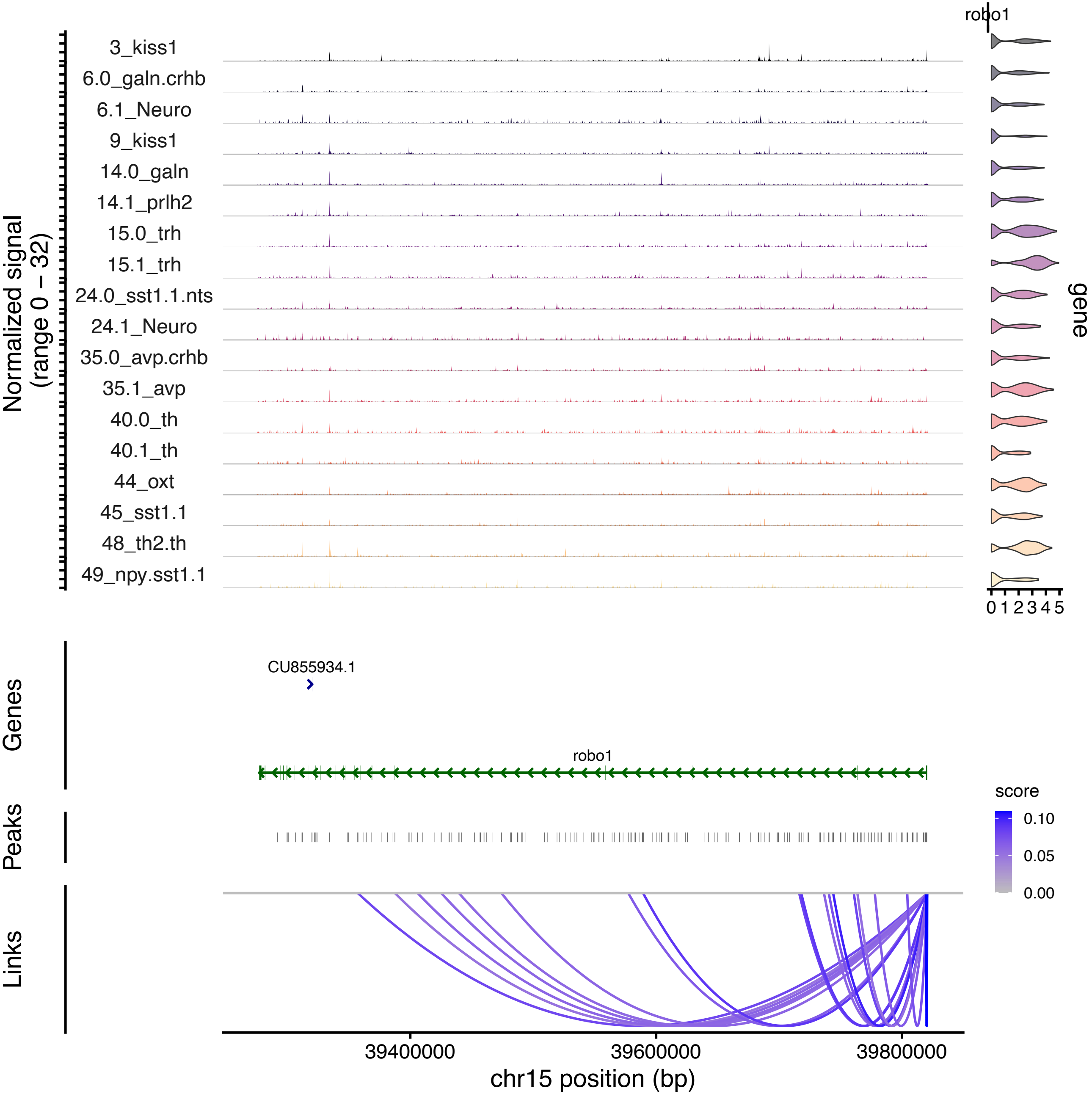

robo1
Normalized signal
(range 0 – 32)
3_kiss1
6.0_galn.crhb
6.1_Neuro
9_kiss1
14.0_galn
14.1_prlh2
15.0_trh
15.1_trh
24.0_sst1.1.nts
24.1_Neuro
35.0_avp.crhb
35.1_avp
40.0_th
40.1_th
44_oxt
45_sst1.1
48_th2.th
49_npy.sst1.1
gene
0 1 2 3 4 5
Genes
CU855934.1
robo1
Peaks
score
0.10
0.05
0.00
Links
39400000
39600000
39800000
chr15 position (bp)

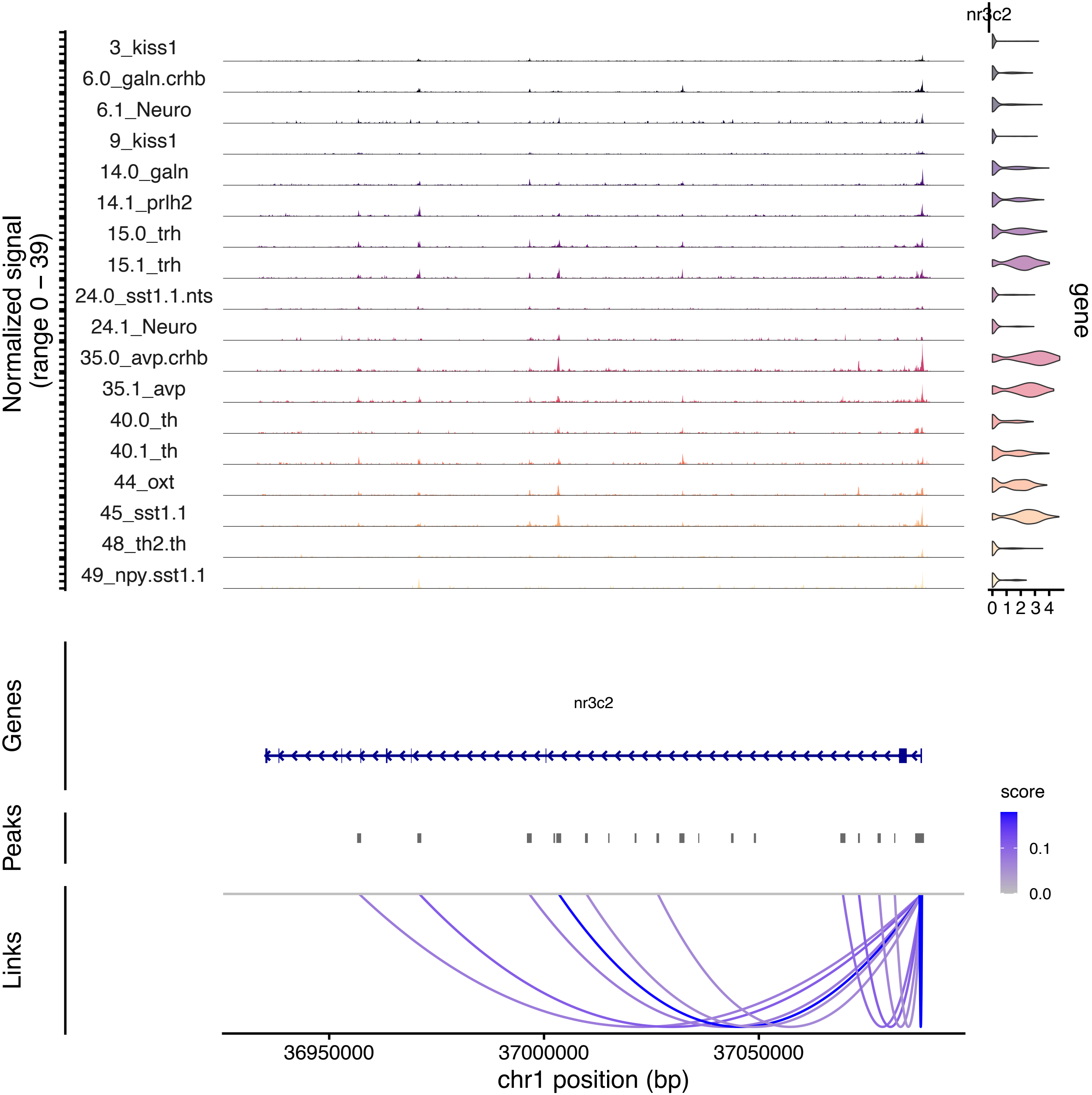

nr3c2
Normalized signal
(range 0 – 39)
3_kiss1
6.0_galn.crhb
6.1_Neuro
9_kiss1
14.0_galn
14.1_prlh2
15.0_trh
15.1_trh
24.0_sst1.1.nts
24.1_Neuro
35.0_avp.crhb
35.1_avp
40.0_th
40.1_th
44_oxt
45_sst1.1
48_th2.th
49_npy.sst1.1
gene
0 1 2 3 4
Genes
nr3c2
Peaks
score
0.1
0.0
Links
36950000
37000000
37050000
chr1 position (bp)

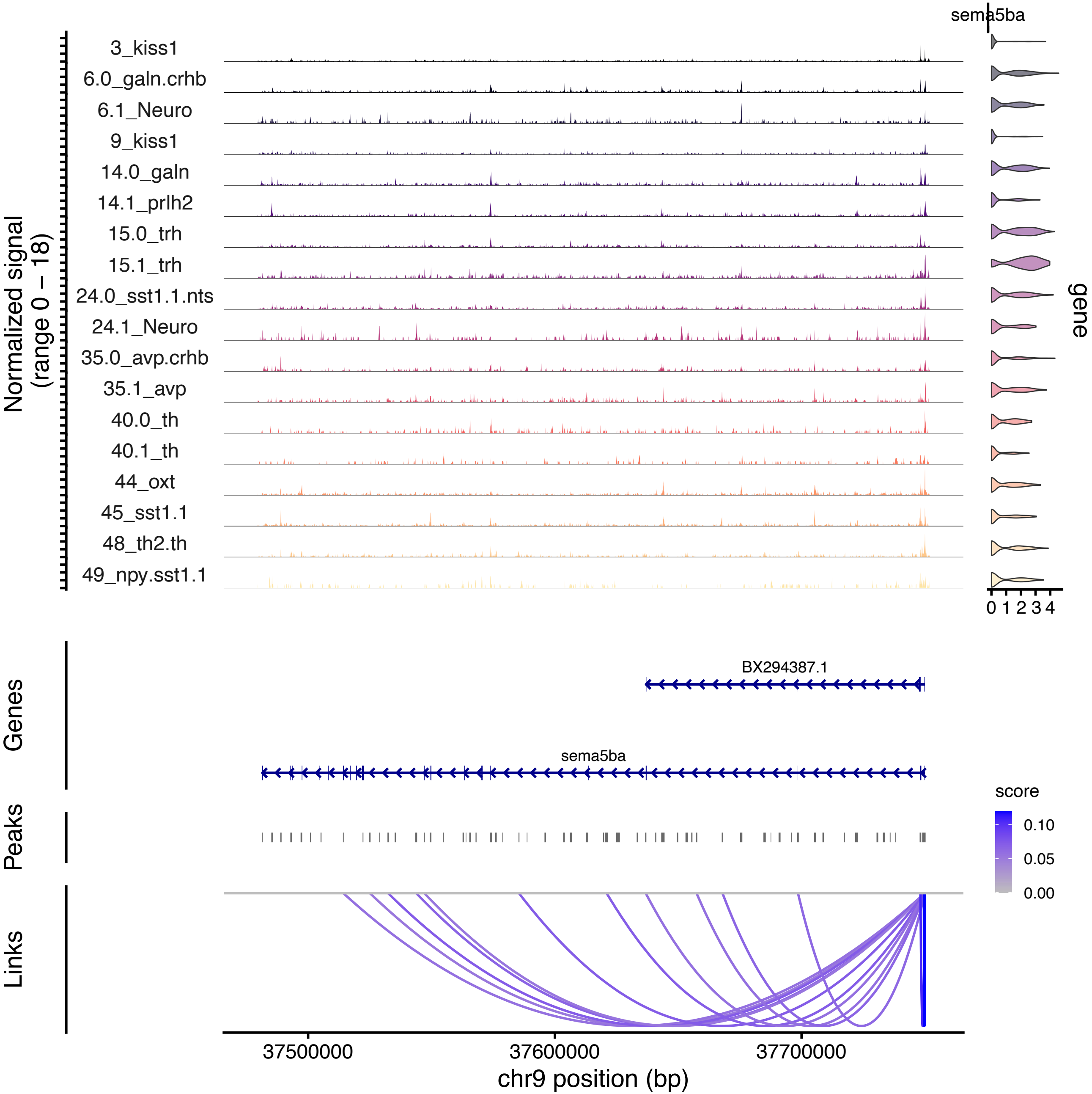

sema5ba
Normalized signal
(range 0 – 18)
3_kiss1
6.0_galn.crhb
6.1_Neuro
9_kiss1
14.0_galn
14.1_prlh2
15.0_trh
15.1_trh
24.0_sst1.1.nts
24.1_Neuro
35.0_avp.crhb
35.1_avp
40.0_th
40.1_th
44_oxt
45_sst1.1
48_th2.th
49_npy.sst1.1
gene
0 1 2 3 4
Genes
BX294387.1
sema5ba
Peaks
score
0.10
0.05
0.00
Links
37500000
37600000
37700000
chr9 position (bp)

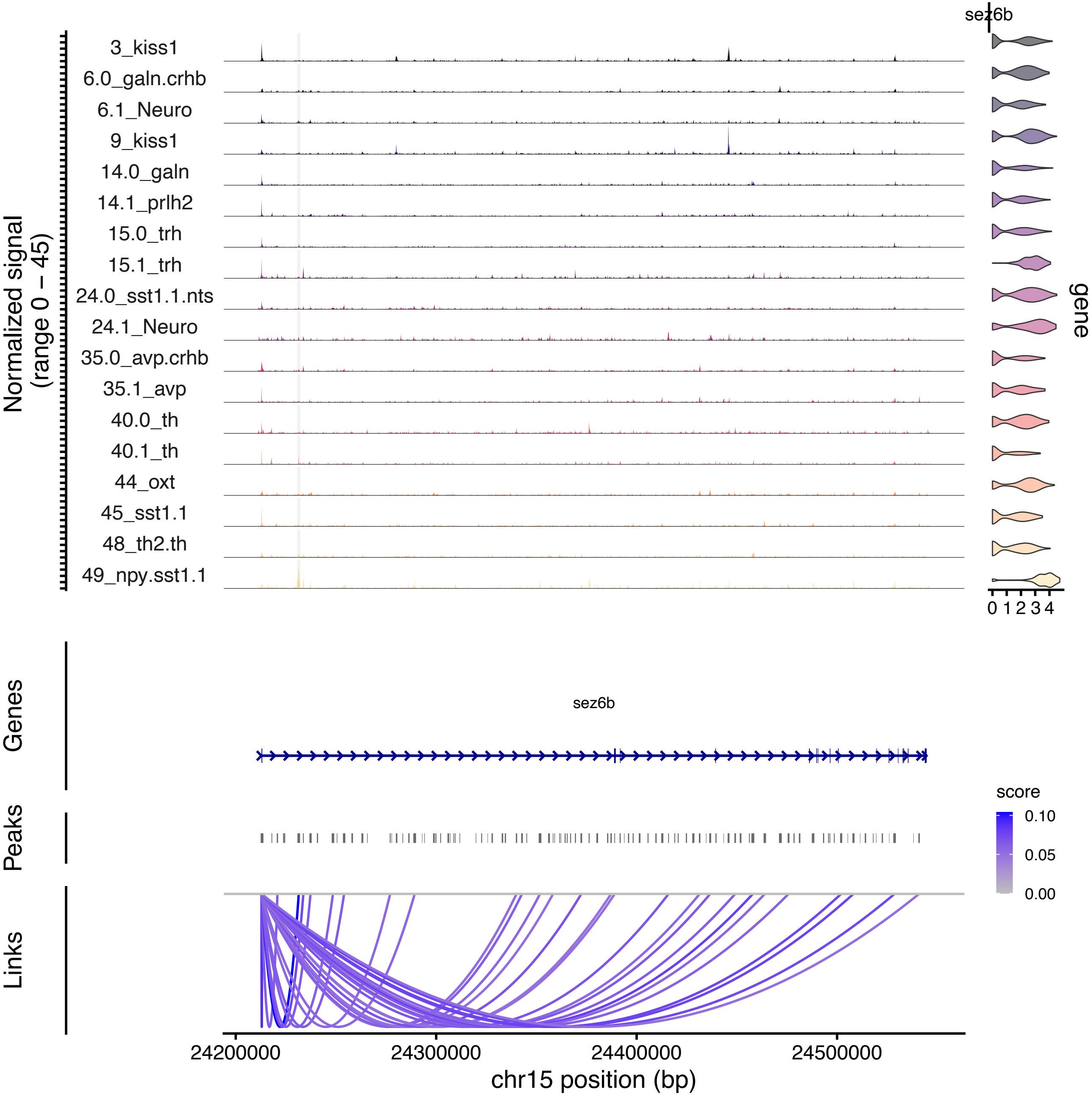

sez6b
Normalized signal
(range 0 – 45)
3_kiss1
6.0_galn.crhb
6.1_Neuro
9_kiss1
14.0_galn
14.1_prlh2
15.0_trh
15.1_trh
24.0_sst1.1.nts
24.1_Neuro
35.0_avp.crhb
35.1_avp
40.0_th
40.1_th
44_oxt
45_sst1.1
48_th2.th
49_npy.sst1.1
gene
0 1 2 3 4
Genes
sez6b
Peaks
Links
score
0.10
0.05
0.00
24200000 24300000 24400000 24500000
chr15 position (bp)

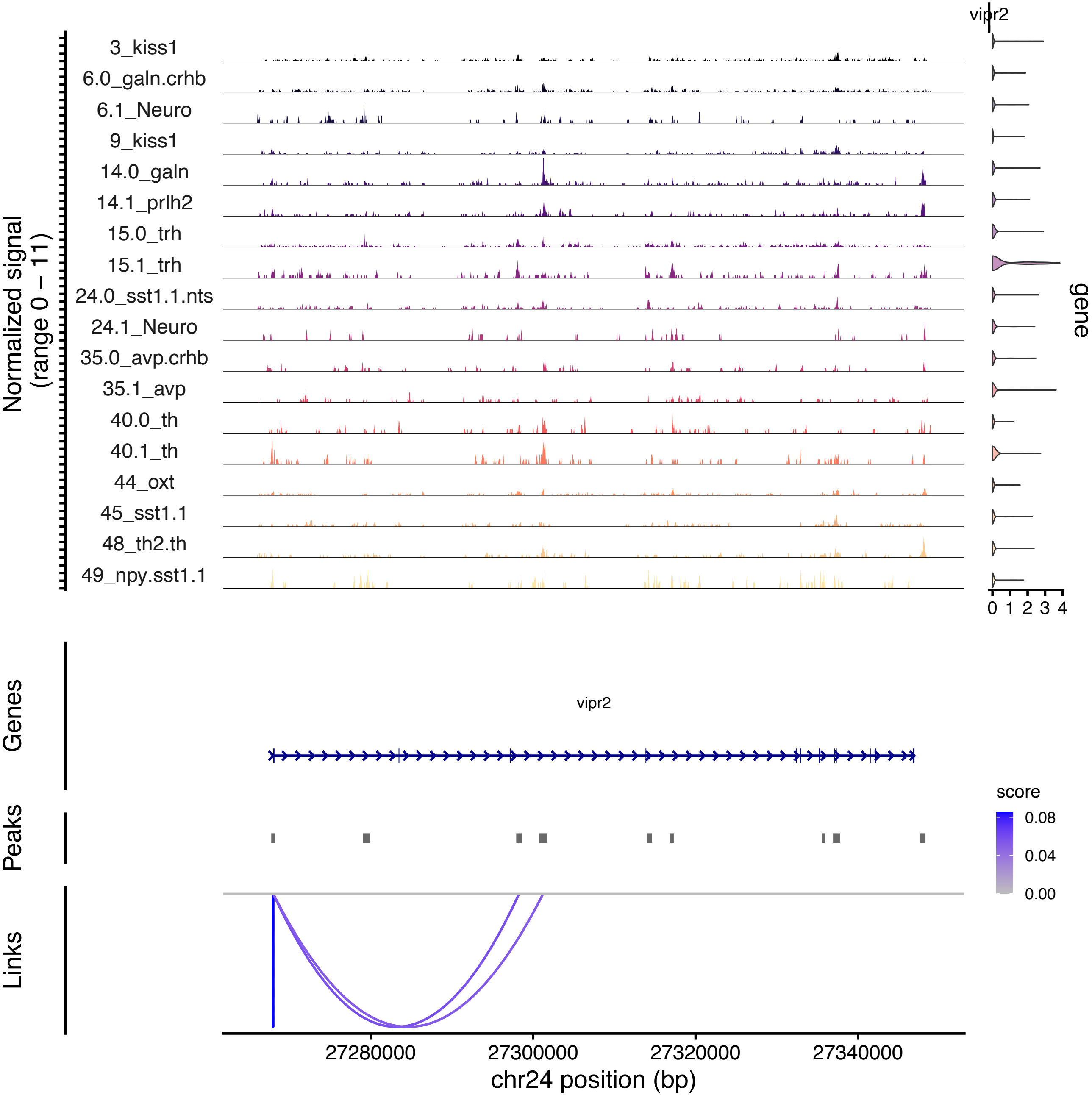

Normalized signal
(range 0 – 11)
3_kiss1
6.0_galn.crhb
6.1_Neuro
9_kiss1
14.0_galn
14.1_prlh2
15.0_trh
15.1_trh
24.0_sst1.1.nts
24.1_Neuro
35.0_avp.crhb
35.1_avp
40.0_th
40.1_th
44_oxt
45_sst1.1
48_th2.th
49_npy.sst1.1
vipr2
gene
0 1 2 3 4
Genes
vipr2
Peaks
Links
score
0.08
0.04
0.00
27280000
27300000
27320000
27340000
chr24 position (bp)

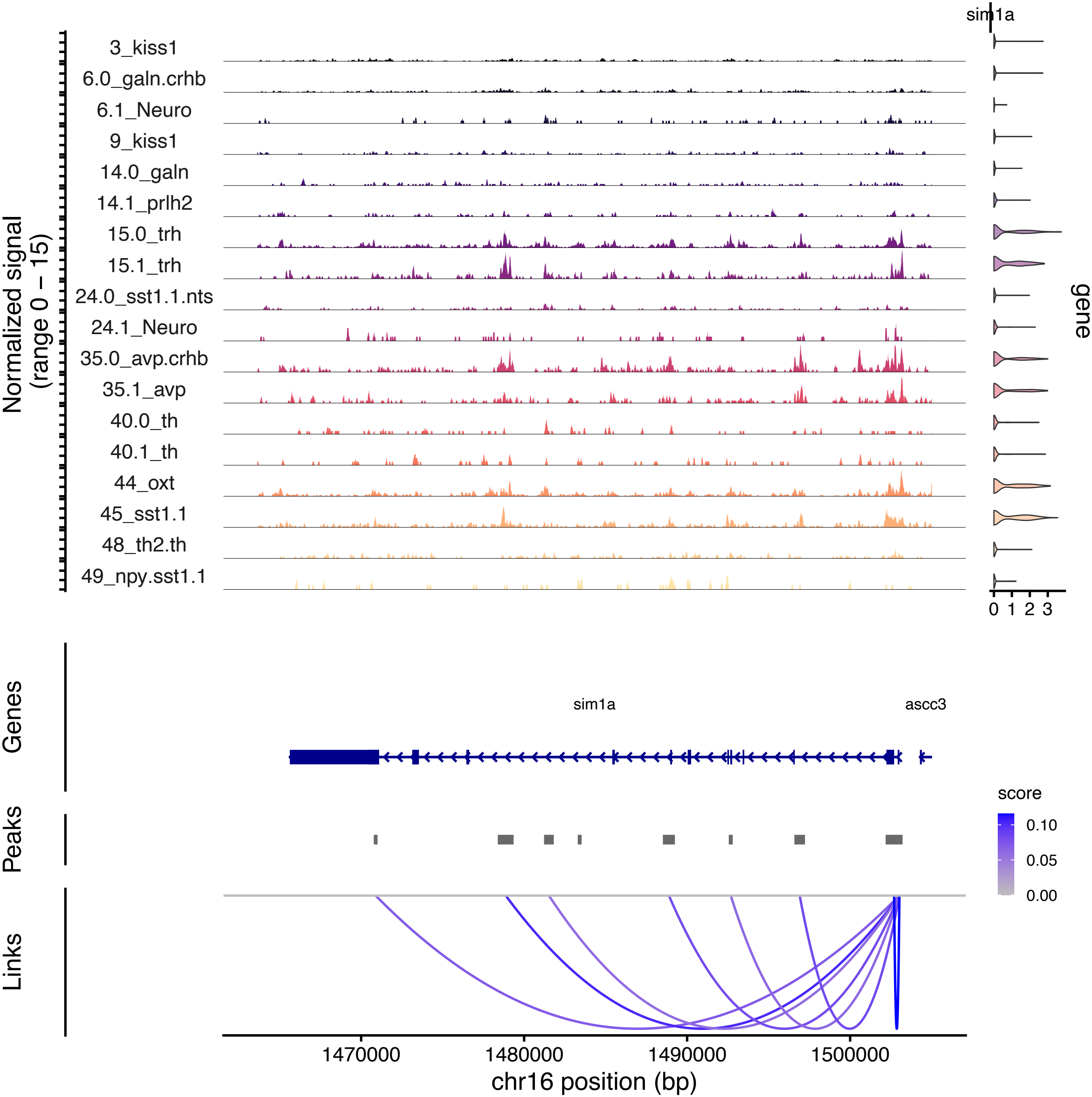

sim1a
Normalized signal
(range 0 – 15)
3_kiss1
6.0_galn.crhb
6.1_Neuro
9_kiss1
14.0_galn
14.1_prlh2
15.0_trh
15.1_trh
24.0_sst1.1.nts
24.1_Neuro
35.0_avp.crhb
35.1_avp
40.0_th
40.1_th
44_oxt
45_sst1.1
48_th2.th
49_npy.sst1.1
gene
0 1 2 3
Genes
sim1a
ascc3
Peaks
score
0.10
0.05
0.00
Links
1470000
1480000
1490000
1500000
chr16 position (bp)

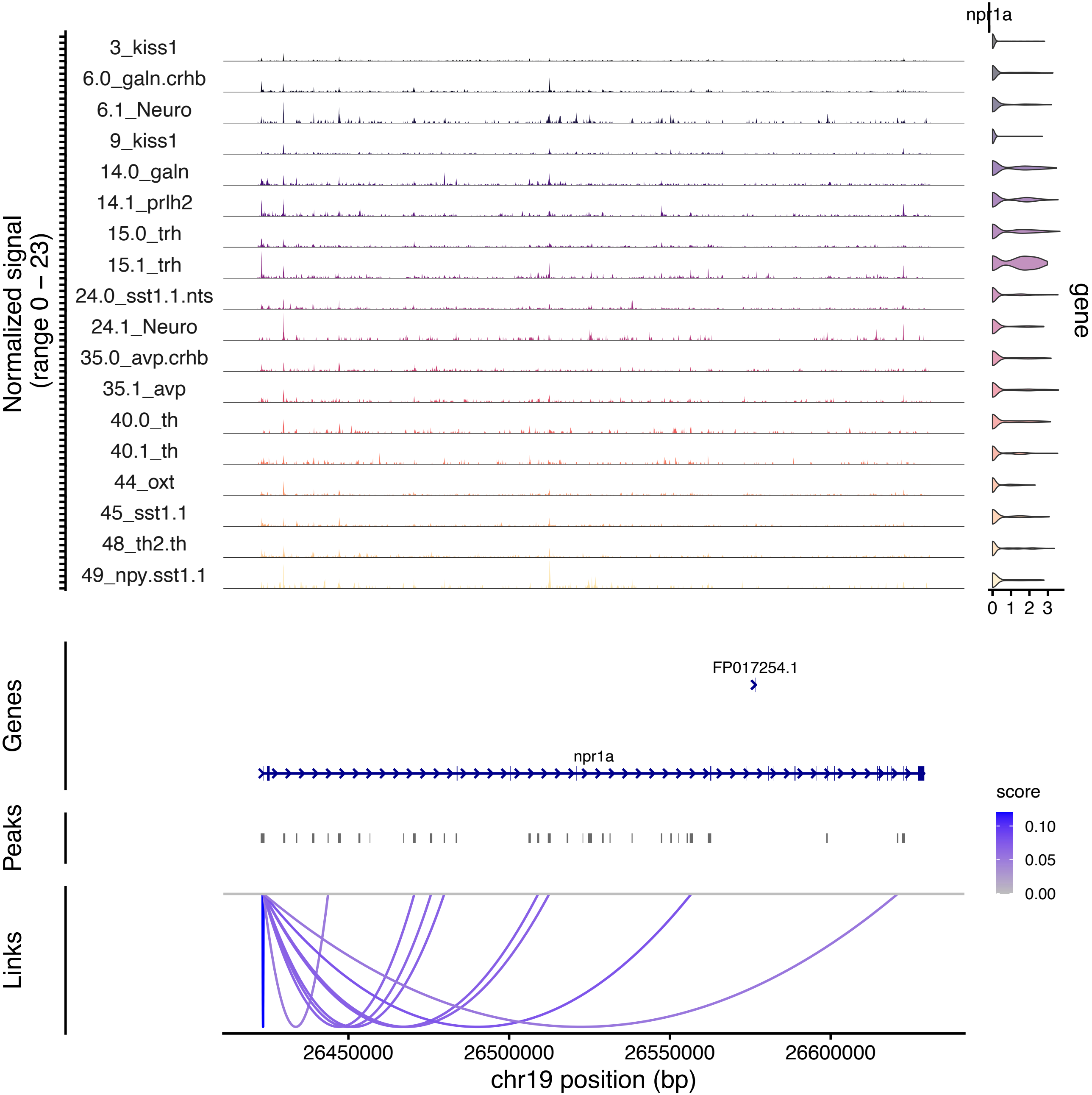

npr1a
Normalized signal
(range 0 – 23)
3_kiss1
6.0_galn.crhb
6.1_Neuro
9_kiss1
14.0_galn
14.1_prlh2
15.0_trh
15.1_trh
24.0_sst1.1.nts
24.1_Neuro
35.0_avp.crhb
35.1_avp
40.0_th
40.1_th
44_oxt
45_sst1.1
48_th2.th
49_npy.sst1.1
gene
0 1 2 3
Genes
FP017254.1
npr1a
Peaks
score
0.10
0.05
0.00
Links
26450000 26500000 26550000 26600000
chr19 position (bp)

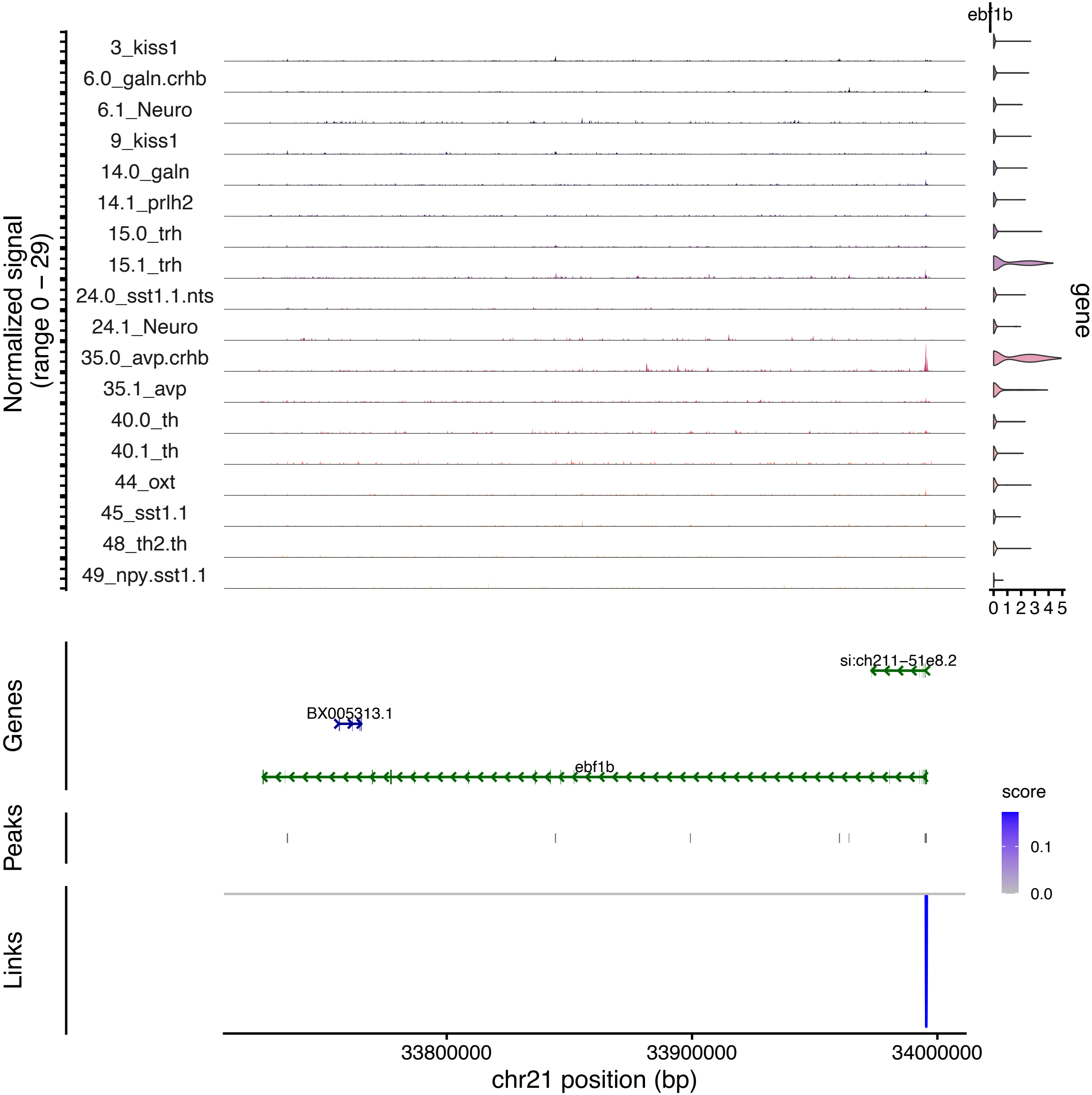

ebf1b
Normalized signal
(range 0 – 29)
3_kiss1
6.0_galn.crhb
6.1_Neuro
9_kiss1
14.0_galn
14.1_prlh2
15.0_trh
15.1_trh
24.0_sst1.1.nts
24.1_Neuro
35.0_avp.crhb
35.1_avp
40.0_th
40.1_th
44_oxt
45_sst1.1
48_th2.th
49_npy.sst1.1
gene
0 1 2 3 4 5
Genes
si:ch211–51e8.2
BX005313.1
ebf1b
Peaks
score
0.1
0.0
Links
33800000
33900000
34000000
chr21 position (bp)

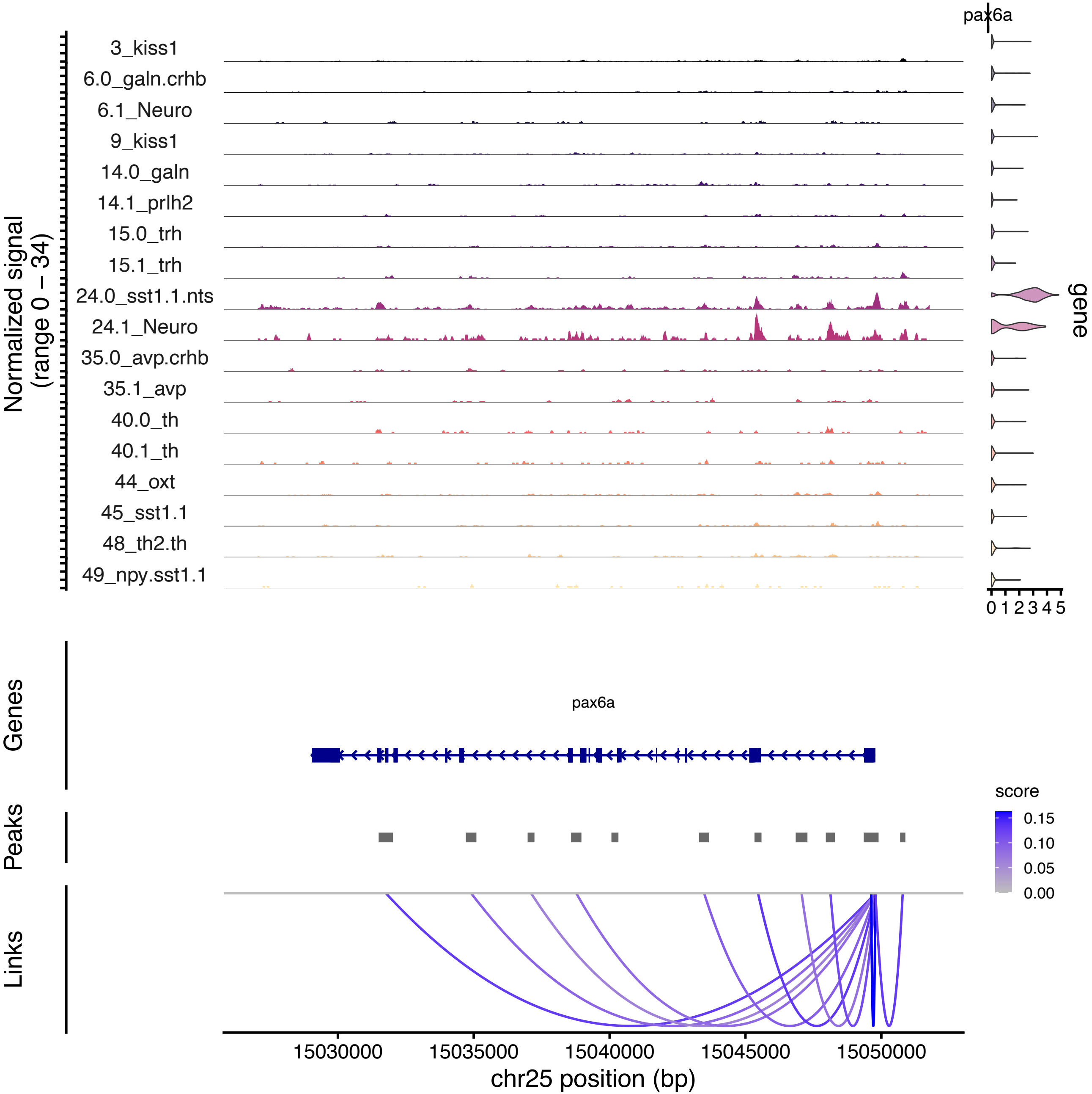

pax6a
Normalized signal
(range 0 – 34)
3_kiss1
6.0_galn.crhb
6.1_Neuro
9_kiss1
14.0_galn
14.1_prlh2
15.0_trh
15.1_trh
24.0_sst1.1.nts
24.1_Neuro
35.0_avp.crhb
35.1_avp
40.0_th
40.1_th
44_oxt
45_sst1.1
48_th2.th
49_npy.sst1.1
gene
0 1 2 3 4 5
Genes
pax6a
Peaks
Links
score
0.15
0.10
0.05
0.00
15030000
15035000
15040000
15045000
15050000
chr25 position (bp)

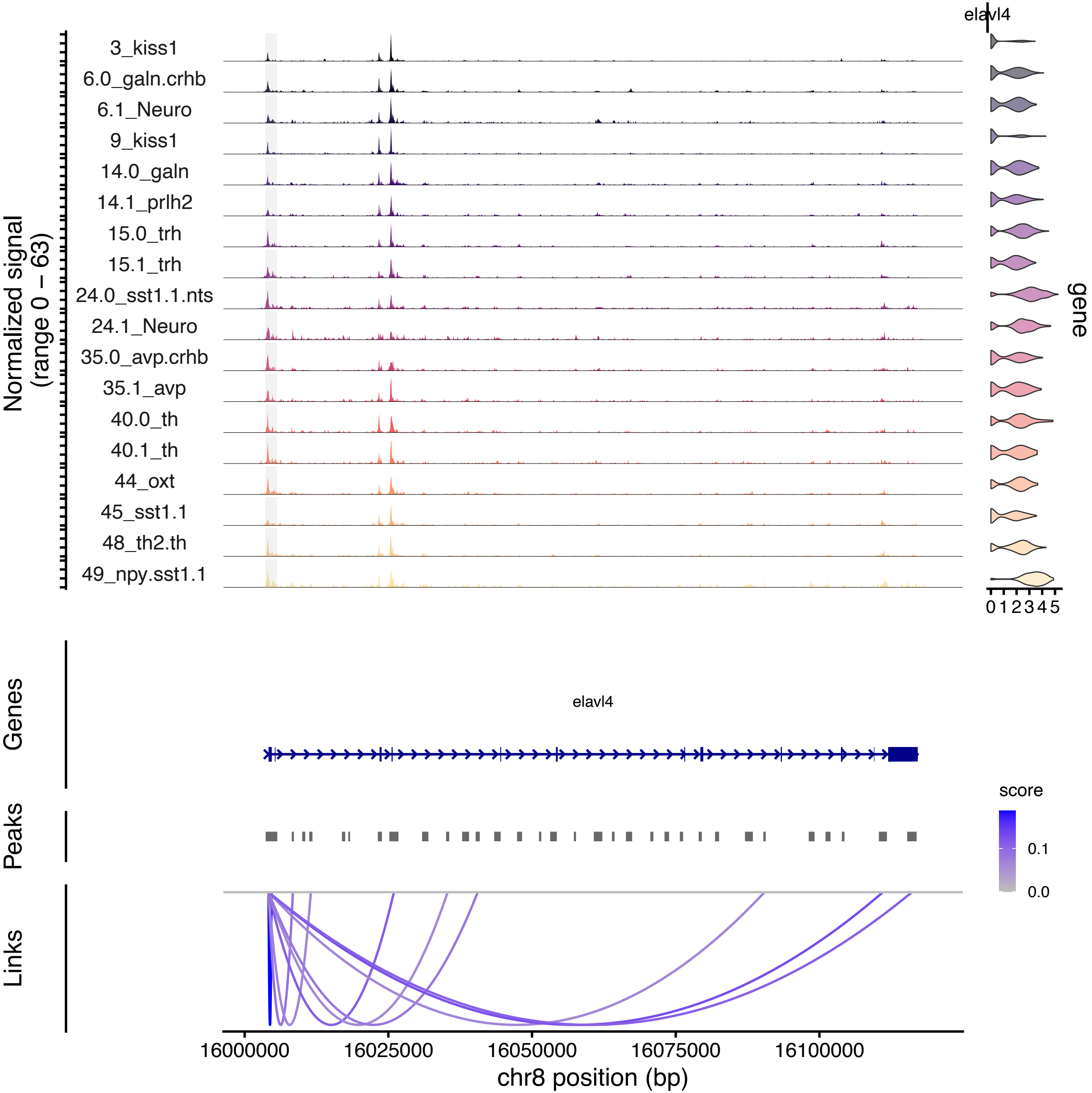

elavl4
Normalized signal
(range 0 – 63)
3_kiss1
6.0_galn.crhb
6.1_Neuro
9_kiss1
14.0_galn
14.1_prlh2
15.0_trh
15.1_trh
24.0_sst1.1.nts
24.1_Neuro
35.0_avp.crhb
35.1_avp
40.0_th
40.1_th
44_oxt
45_sst1.1
48_th2.th
49_npy.sst1.1
gene
0 1 2 3 4 5
Genes
elavl4
Peaks
score
0.1
0.0
Links
16000000
16025000
16050000
16075000
16100000
chr8 position (bp)

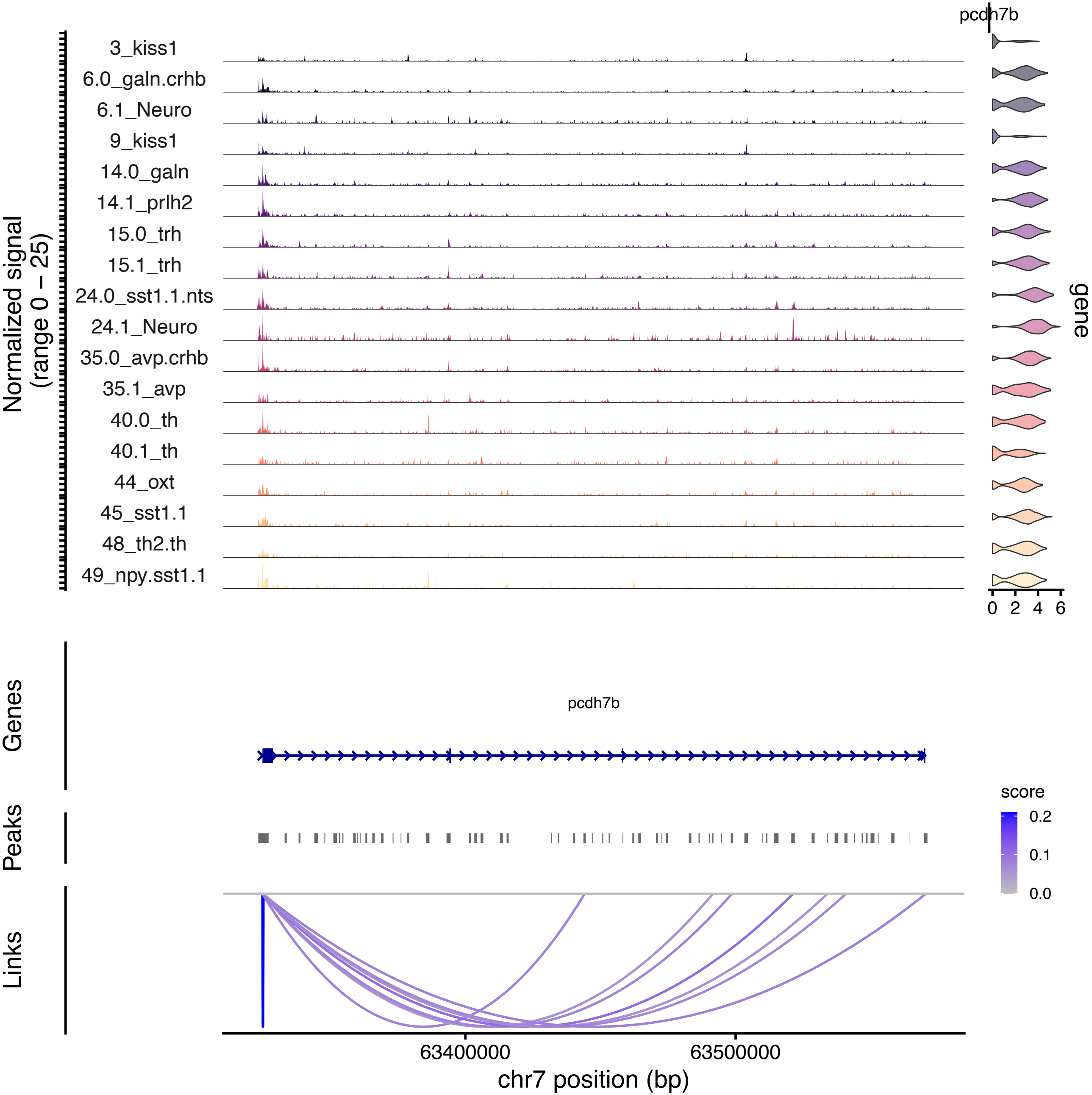

pcdh7b
Normalized signal
(range 0 – 25)
3_kiss1
6.0_galn.crhb
6.1_Neuro
9_kiss1
14.0_galn
14.1_prlh2
15.0_trh
15.1_trh
24.0_sst1.1.nts
24.1_Neuro
35.0_avp.crhb
35.1_avp
40.0_th
40.1_th
44_oxt
45_sst1.1
48_th2.th
49_npy.sst1.1
gene
0 2 4 6
Genes
pcdh7b
Peaks
score
0.2
0.1
0.0
Links
63400000
63500000
chr7 position (bp)

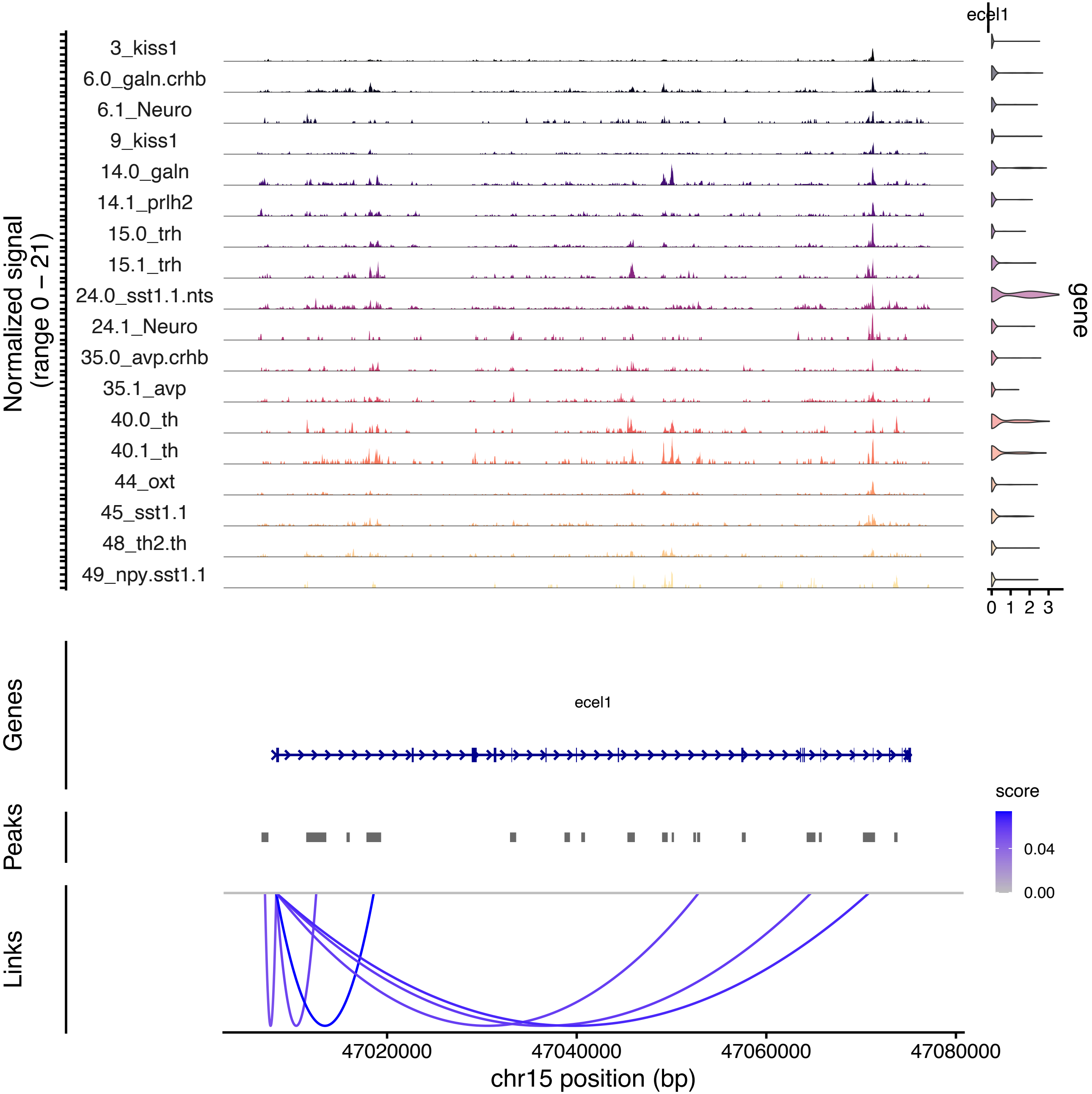

ecel1
Normalized signal
(range 0 – 21)
3_kiss1
6.0_galn.crhb
6.1_Neuro
9_kiss1
14.0_galn
14.1_prlh2
15.0_trh
15.1_trh
24.0_sst1.1.nts
24.1_Neuro
35.0_avp.crhb
35.1_avp
40.0_th
40.1_th
44_oxt
45_sst1.1
48_th2.th
49_npy.sst1.1
gene
0 1 2 3
Genes
ecel1
Peaks
Links
score
0.04
0.00
47020000
47040000
47060000
47080000
chr15 position (bp)

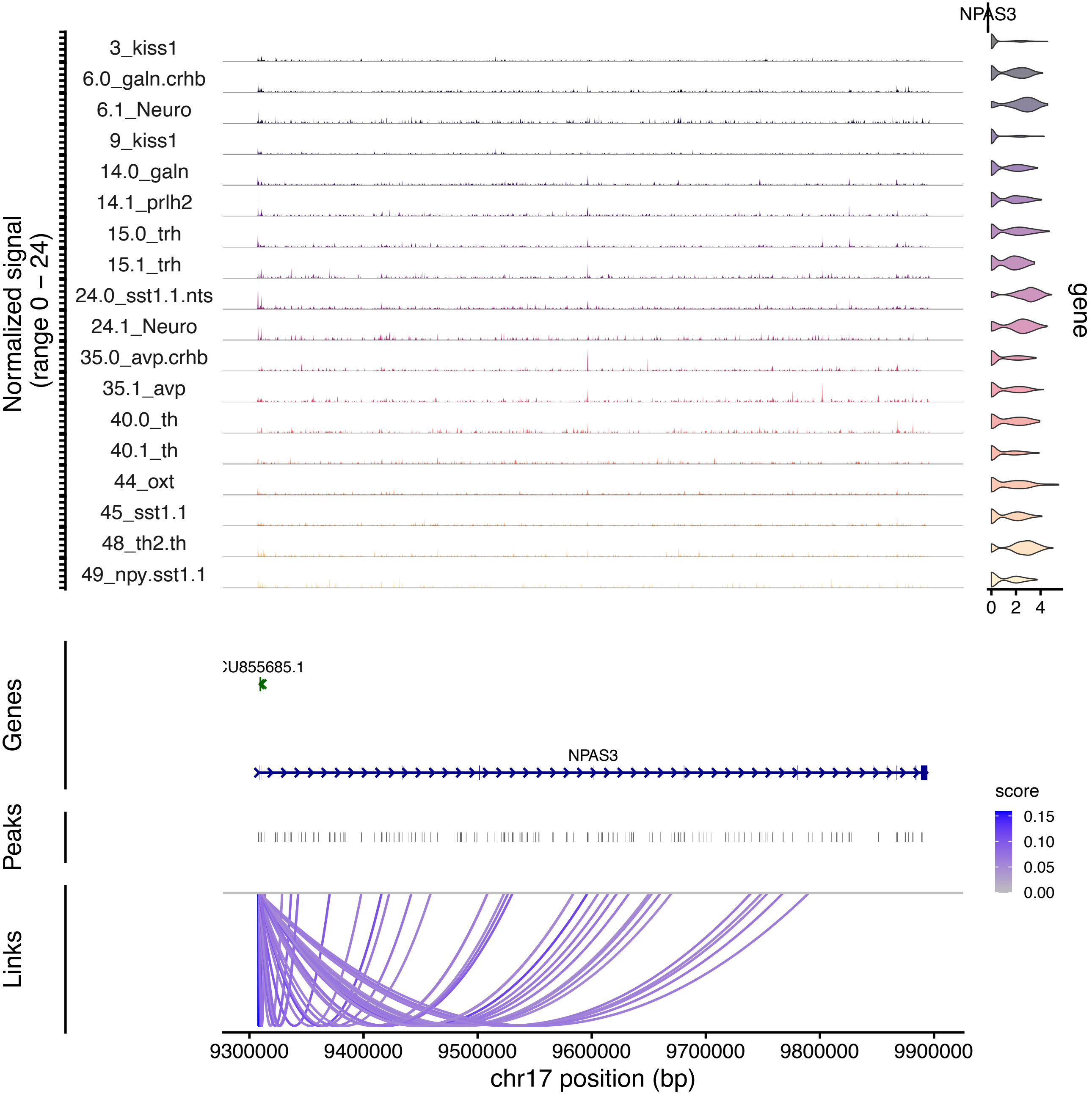

NPAS3
Normalized signal
(range 0 – 24)
3_kiss1
6.0_galn.crhb
6.1_Neuro
9_kiss1
14.0_galn
14.1_prlh2
15.0_trh
15.1_trh
24.0_sst1.1.nts
24.1_Neuro
35.0_avp.crhb
35.1_avp
40.0_th
40.1_th
44_oxt
45_sst1.1
48_th2.th
49_npy.sst1.1
gene
0 2 4
Genes
CU855685.1
NPAS3
Peaks
Links
score
0.15
0.10
0.05
0.00
9300000 9400000 9500000 9600000 9700000 9800000 9900000
chr17 position (bp)

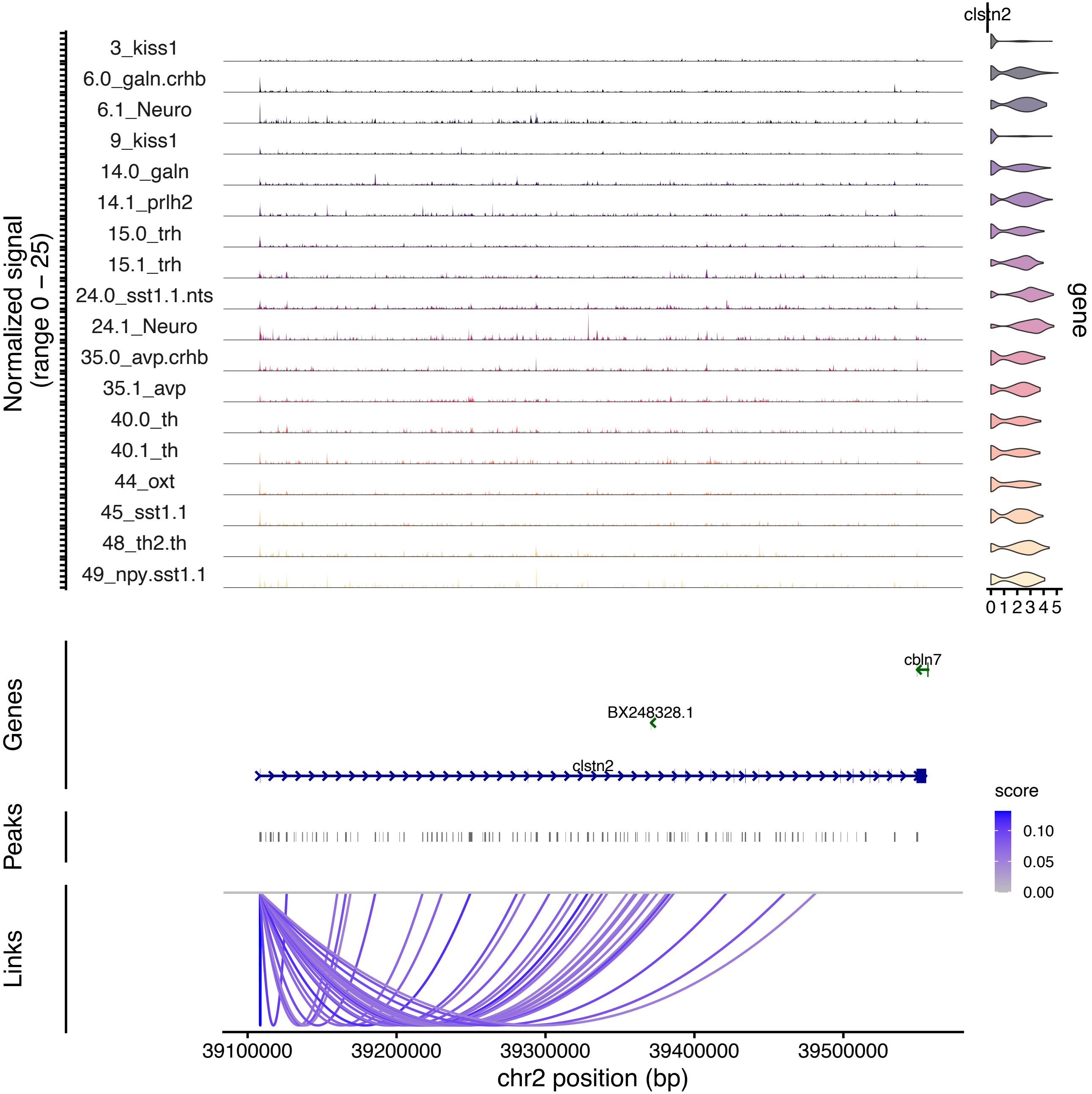

clstn2
Normalized signal
(range 0 – 25)
3_kiss1
6.0_galn.crhb
6.1_Neuro
9_kiss1
14.0_galn
14.1_prlh2
15.0_trh
15.1_trh
24.0_sst1.1.nts
24.1_Neuro
35.0_avp.crhb
35.1_avp
40.0_th
40.1_th
44_oxt
45_sst1.1
48_th2.th
49_npy.sst1.1
gene
0 1 2 3 4 5
Genes
cbln7
BX248328.1
clstn2
Peaks
score
0.10
0.05
0.00
Links
39100000
39200000
39300000
39400000
39500000
chr2 position (bp)

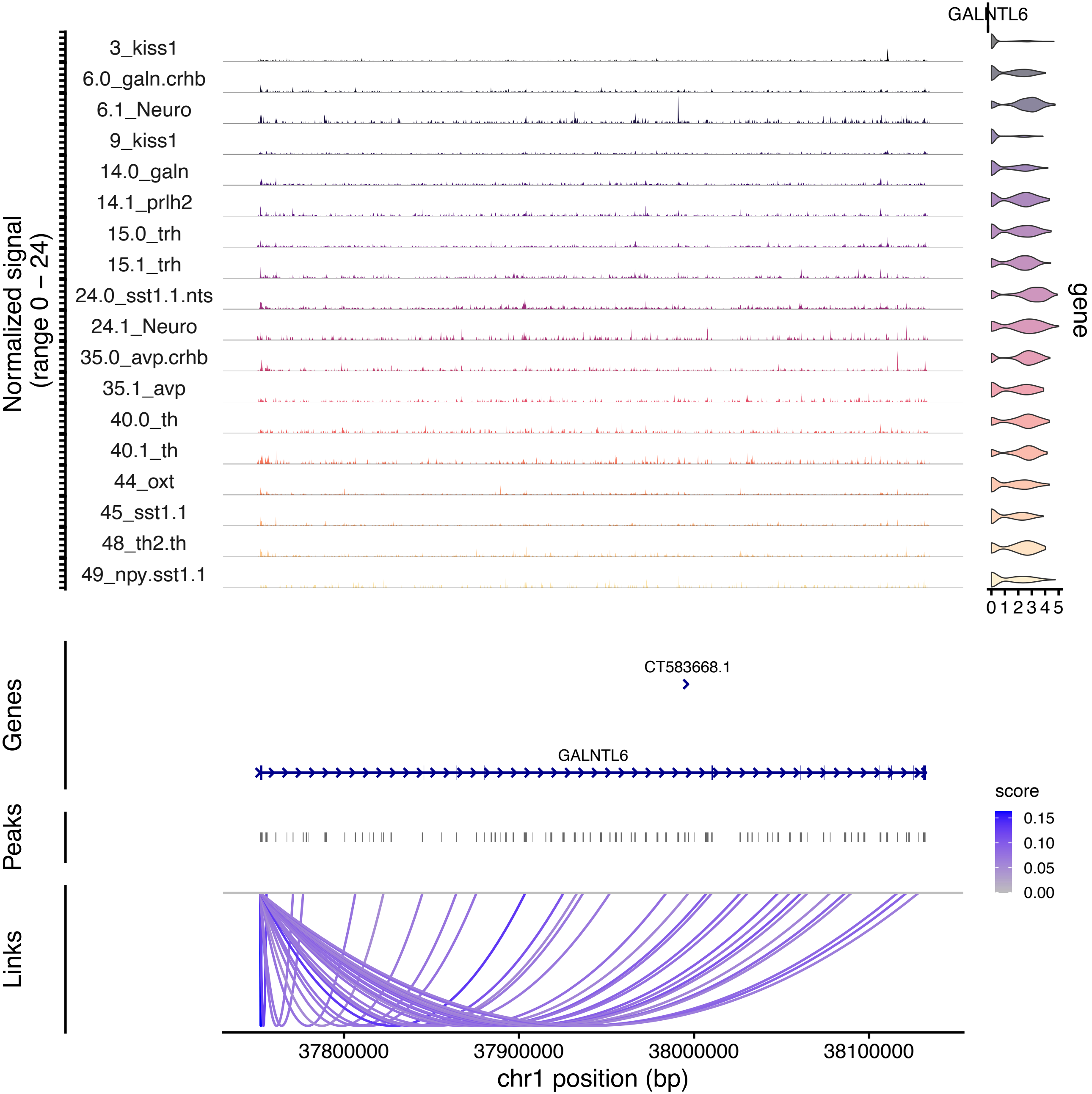

GALNTL6
Normalized signal
(range 0 – 24)
3_kiss1
6.0_galn.crhb
6.1_Neuro
9_kiss1
14.0_galn
14.1_prlh2
15.0_trh
15.1_trh
24.0_sst1.1.nts
24.1_Neuro
35.0_avp.crhb
35.1_avp
40.0_th
40.1_th
44_oxt
45_sst1.1
48_th2.th
49_npy.sst1.1
gene
0 1 2 3 4 5
Genes
CT583668.1
GALNTL6
Peaks
score
0.15
0.10
0.05
0.00
Links
37800000
37900000
38000000
38100000
chr1 position (bp)

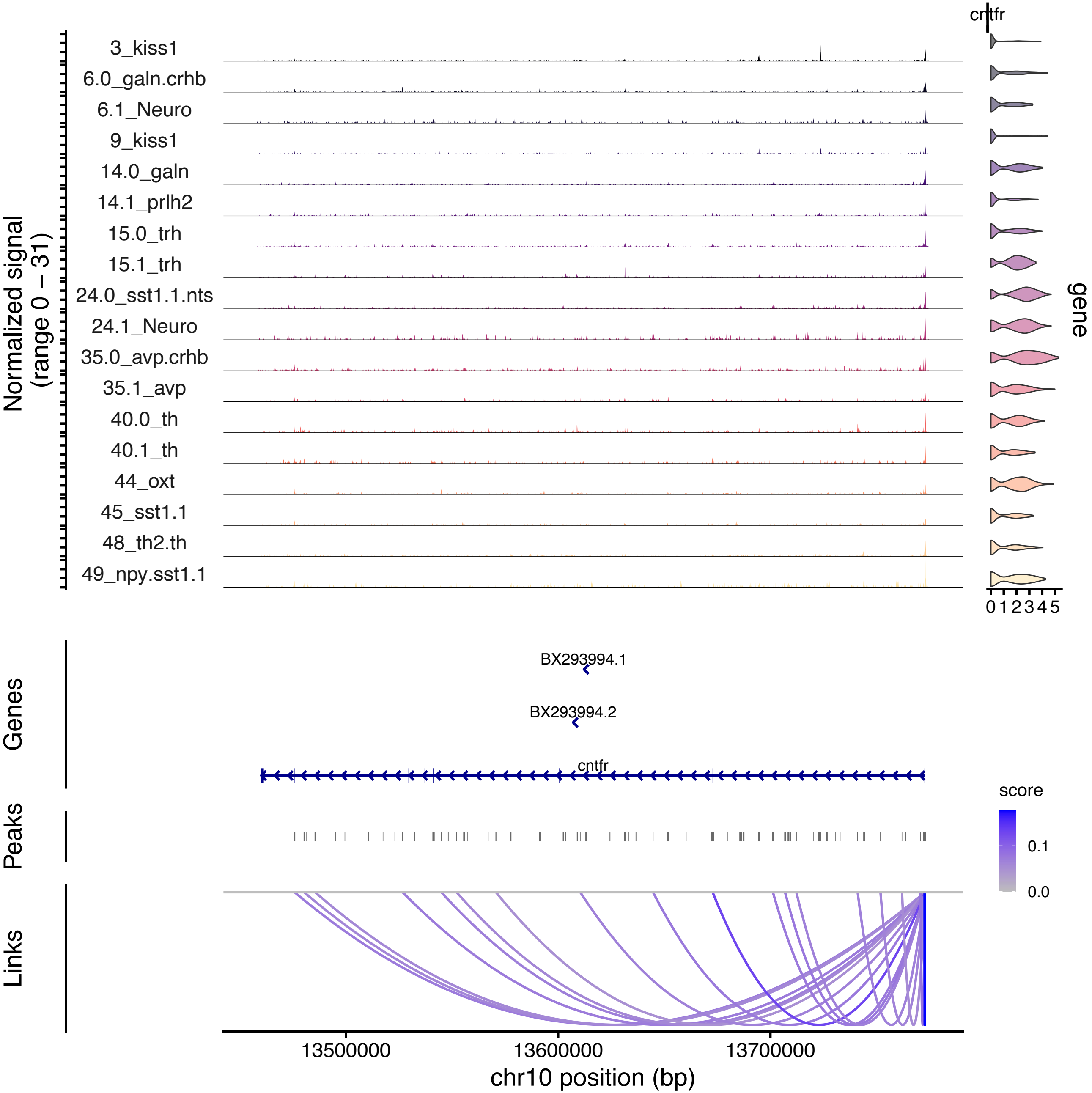

cntfr
Normalized signal
(range 0 – 31)
3_kiss1
6.0_galn.crhb
6.1_Neuro
9_kiss1
14.0_galn
14.1_prlh2
15.0_trh
15.1_trh
24.0_sst1.1.nts
24.1_Neuro
35.0_avp.crhb
35.1_avp
40.0_th
40.1_th
44_oxt
45_sst1.1
48_th2.th
49_npy.sst1.1
gene
0 1 2 3 4 5
Genes
BX293994.1
BX293994.2
cntfr
Peaks
Links
score
0.1
0.0
13500000
13600000
13700000
chr10 position (bp)

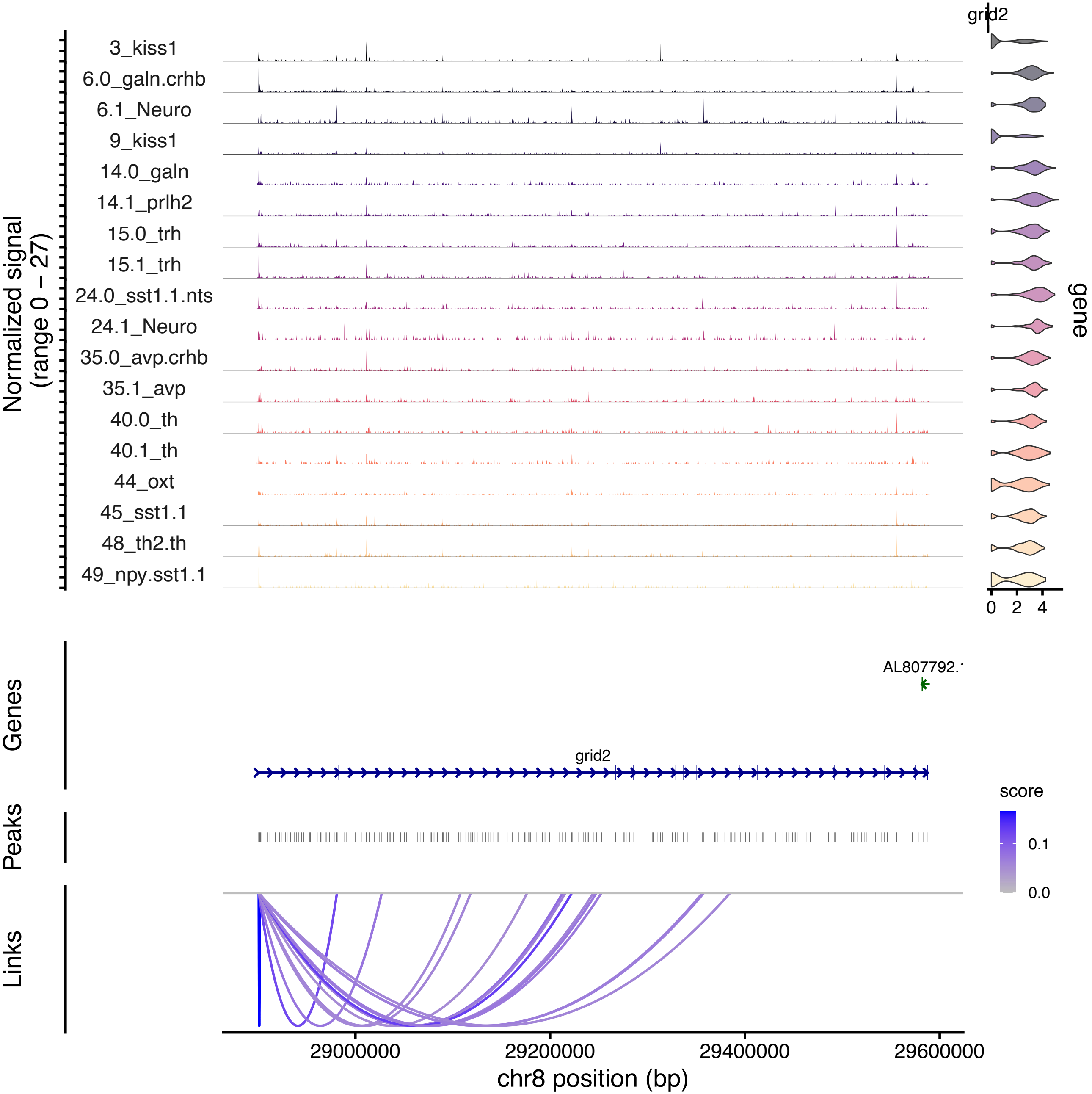

grid2
Normalized signal
(range 0 – 27)
3_kiss1
6.0_galn.crhb
6.1_Neuro
9_kiss1
14.0_galn
14.1_prlh2
15.0_trh
15.1_trh
24.0_sst1.1.nts
24.1_Neuro
35.0_avp.crhb
35.1_avp
40.0_th
40.1_th
44_oxt
45_sst1.1
48_th2.th
49_npy.sst1.1
gene
0 2 4
Genes
AL807792.
grid2
Peaks
score
0.1
0.0
Links
29000000 29200000 29400000 29600000
chr8 position (bp)

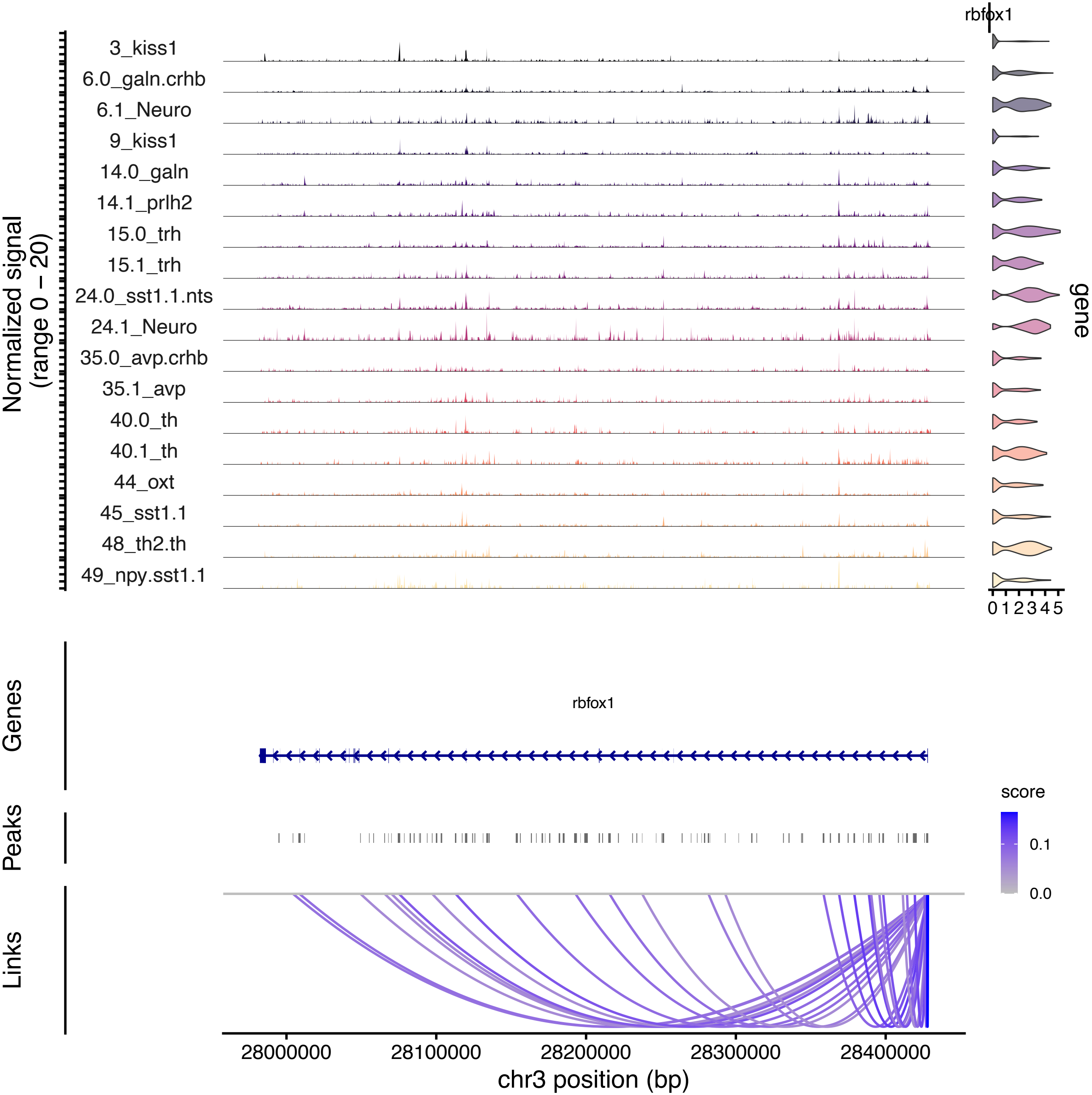

rbfox1
Normalized signal
(range 0 – 20)
3_kiss1
6.0_galn.crhb
6.1_Neuro
9_kiss1
14.0_galn
14.1_prlh2
15.0_trh
15.1_trh
24.0_sst1.1.nts
24.1_Neuro
35.0_avp.crhb
35.1_avp
40.0_th
40.1_th
44_oxt
45_sst1.1
48_th2.th
49_npy.sst1.1
gene
0 1 2 3 4 5
Genes
rbfox1
Peaks
score
0.1
0.0
Links
28000000
28100000
28200000
28300000
28400000
chr3 position (bp)

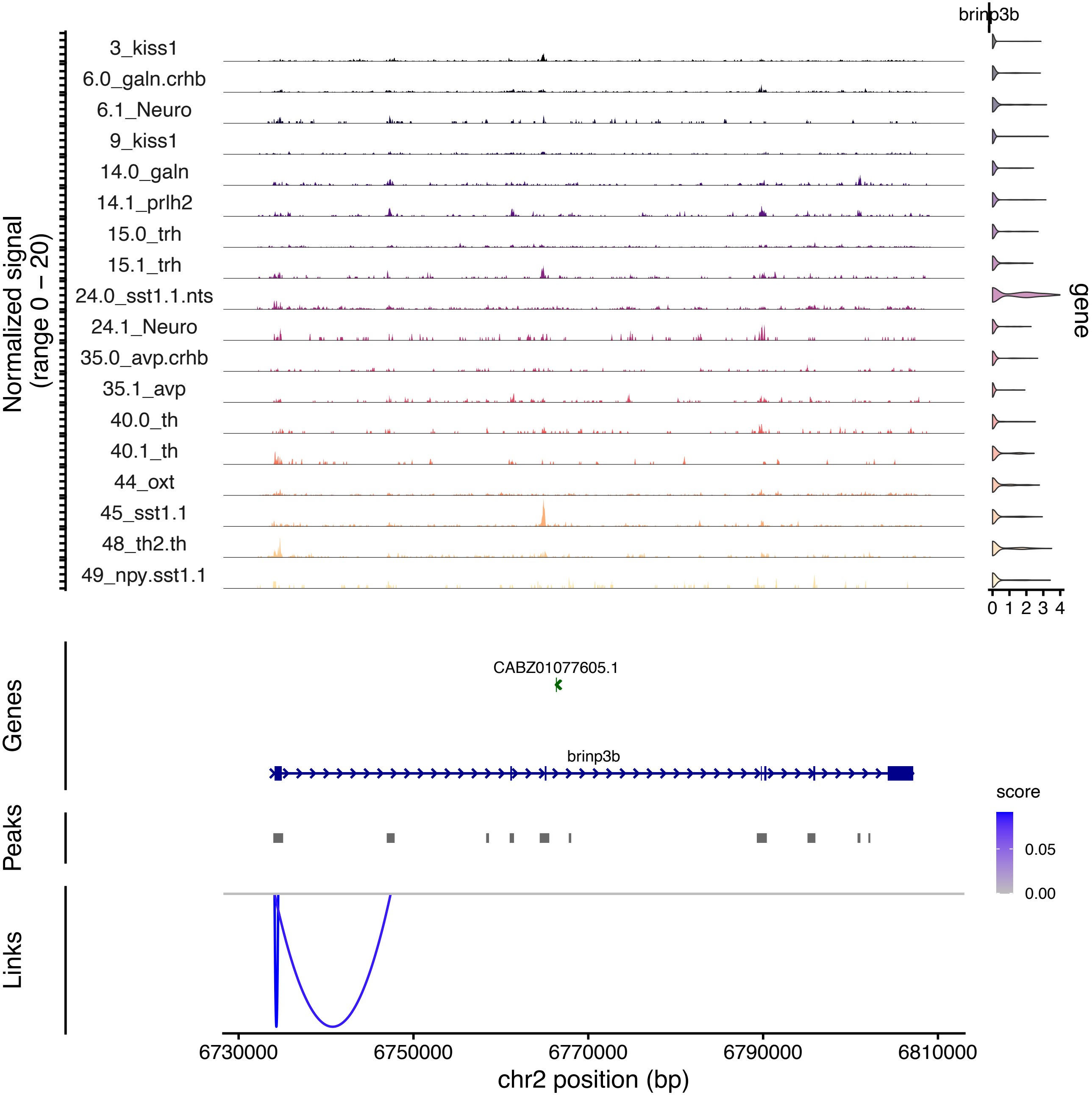

Normalized signal
(range 0 – 20)
3_kiss1
6.0_galn.crhb
6.1_Neuro
9_kiss1
14.0_galn
14.1_prlh2
15.0_trh
15.1_trh
24.0_sst1.1.nts
24.1_Neuro
35.0_avp.crhb
35.1_avp
40.0_th
40.1_th
44_oxt
45_sst1.1
48_th2.th
49_npy.sst1.1
brinp3b
gene
0 1 2 3 4
Genes
CABZ01077605.1
brinp3b
Peaks
Links
score
0.05
0.00
6730000 6750000 6770000 6790000 6810000
chr2 position (bp)

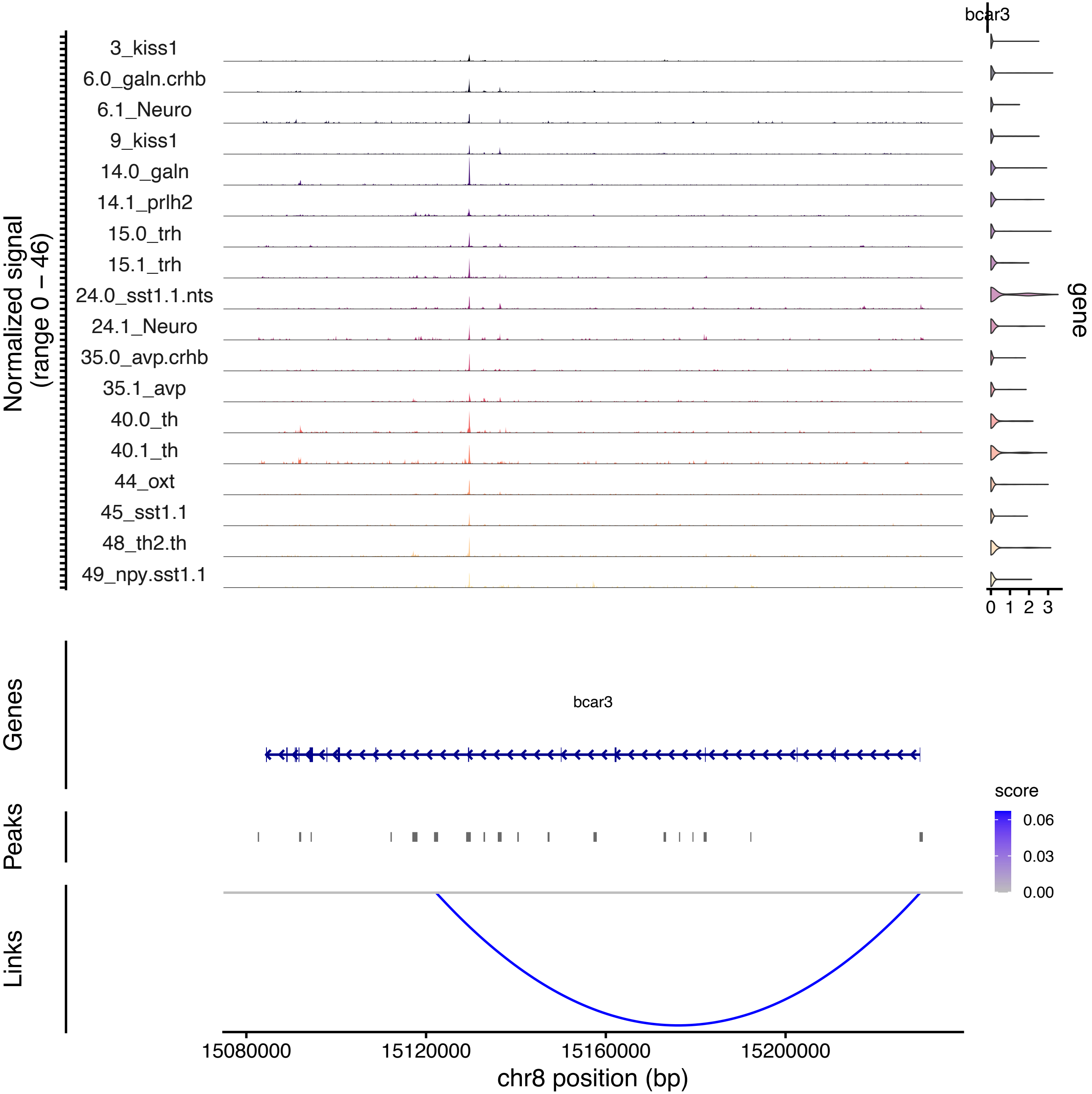

Normalized signal
(range 0 – 46)
3_kiss1
6.0_galn.crhb
6.1_Neuro
9_kiss1
14.0_galn
14.1_prlh2
15.0_trh
15.1_trh
24.0_sst1.1.nts
24.1_Neuro
35.0_avp.crhb
35.1_avp
40.0_th
40.1_th
44_oxt
45_sst1.1
48_th2.th
49_npy.sst1.1
bcar3
gene
0 1 2 3
Genes
bcar3
Peaks
Links
score
0.06
0.03
0.00
15080000 15120000 15160000 15200000
chr8 position (bp)

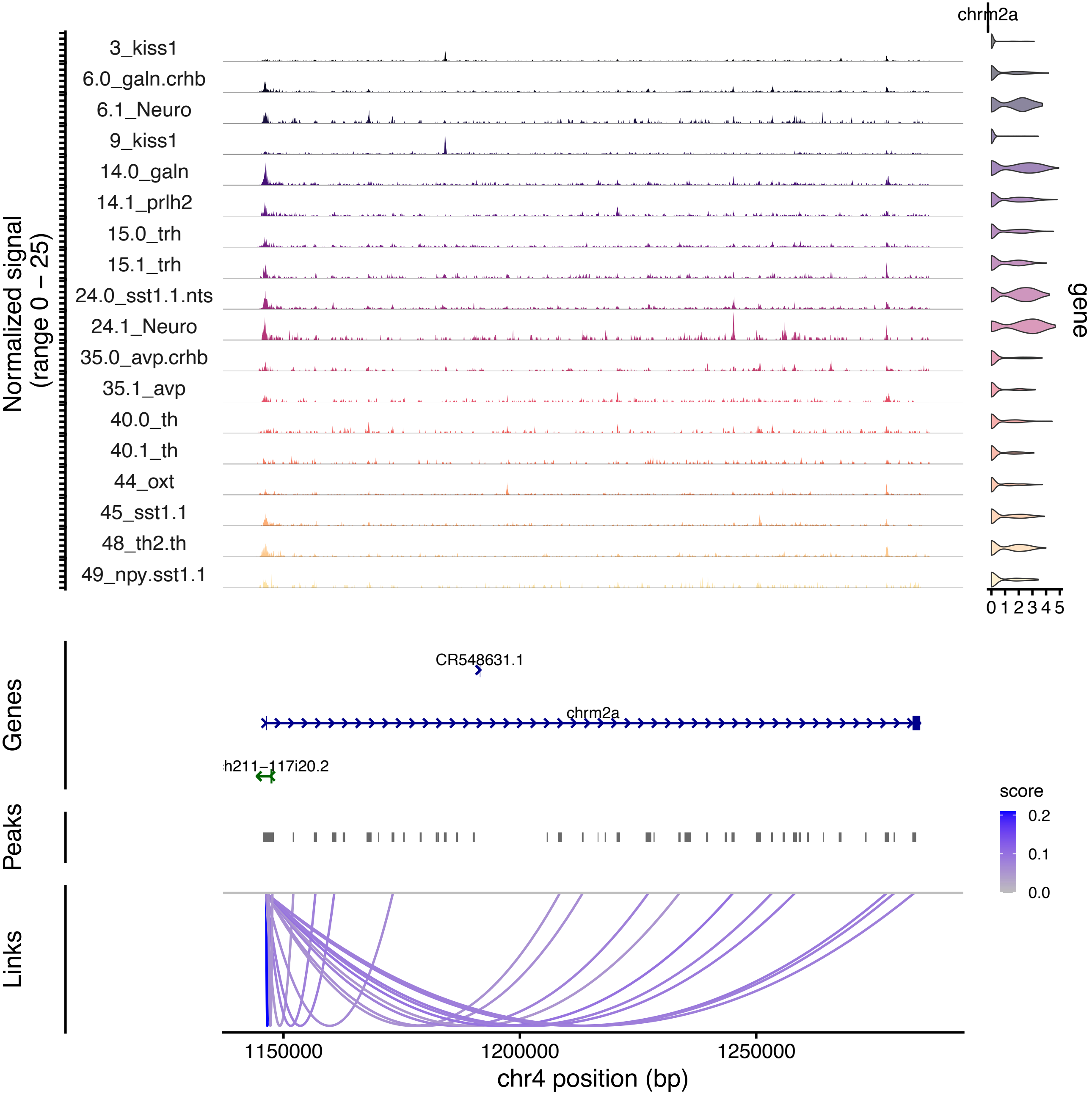

Normalized signal
(range 0 – 25)
3_kiss1
6.0_galn.crhb
6.1_Neuro
9_kiss1
14.0_galn
14.1_prlh2
15.0_trh
15.1_trh
24.0_sst1.1.nts
24.1_Neuro
35.0_avp.crhb
35.1_avp
40.0_th
40.1_th
44_oxt
45_sst1.1
48_th2.th
49_npy.sst1.1
chrm2a
gene
0 1 2 3 4 5
Genes
CR548631.1
chrm2a
h211−117i20.2
Peaks
score
0.2
0.1
0.0
Links
1150000
1200000
1250000
chr4 position (bp)

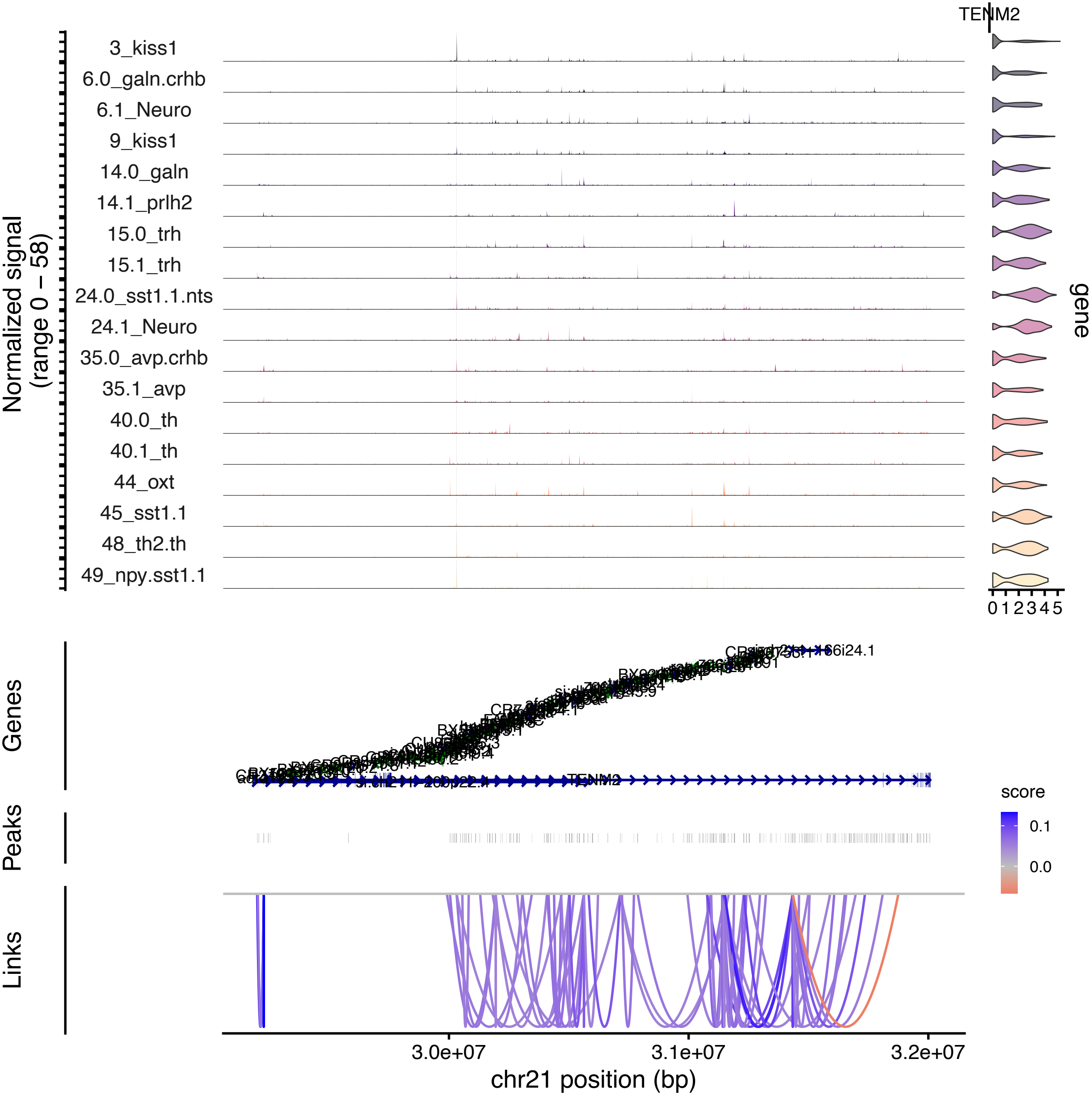

TENM2
Normalized signal
(range 0 – 58)
3_kiss1
6.0_galn.crhb
6.1_Neuro
9_kiss1
14.0_galn
14.1_prlh2
15.0_trh
15.1_trh
24.0_sst1.1.nts
24.1_Neuro
35.0_avp.crhb
35.1_avp
40.0_th
40.1_th
44_oxt
45_sst1.1
48_th2.th
49_npy.sst1.1
gene
0 1 2 3 4 5
Genes
TENM2
Peaks
Links
score
0.1
0.0
3.0e+07
3.1e+07
3.2e+07
chr21 position (bp)

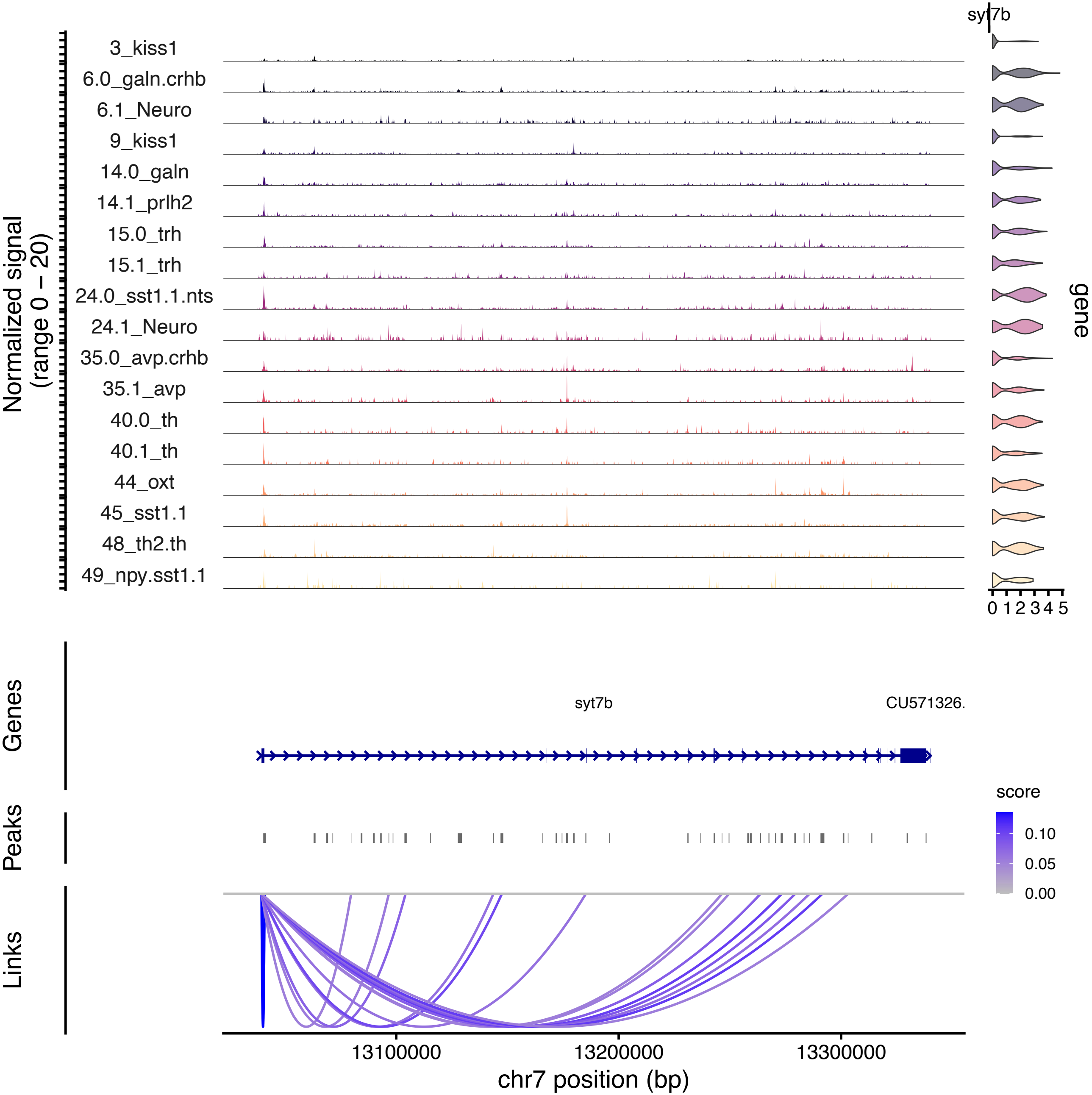

syt7b
Normalized signal
(range 0 – 20)
3_kiss1
6.0_galn.crhb
6.1_Neuro
9_kiss1
14.0_galn
14.1_prlh2
15.0_trh
15.1_trh
24.0_sst1.1.nts
24.1_Neuro
35.0_avp.crhb
35.1_avp
40.0_th
40.1_th
44_oxt
45_sst1.1
48_th2.th
49_npy.sst1.1
gene
0 1 2 3 4 5
Genes
syt7b
CU571326.
Peaks
score
0.10
0.05
0.00
Links
13100000
13200000
13300000
chr7 position (bp)

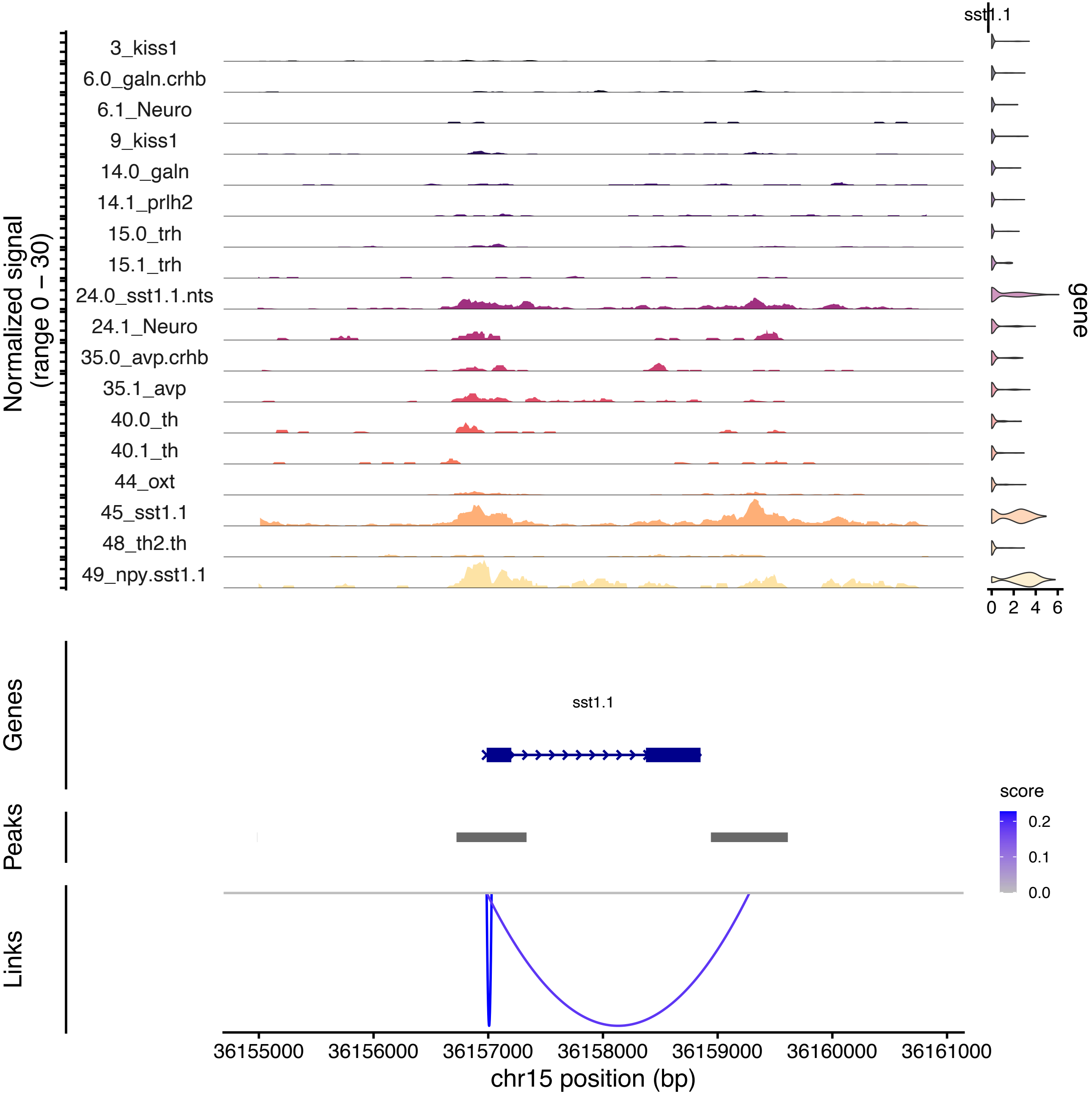

Normalized signal
(range 0 – 30)
3_kiss1
6.0_galn.crhb
6.1_Neuro
9_kiss1
14.0_galn
14.1_prlh2
15.0_trh
15.1_trh
24.0_sst1.1.nts
24.1_Neuro
35.0_avp.crhb
35.1_avp
40.0_th
40.1_th
44_oxt
45_sst1.1
48_th2.th
49_npy.sst1.1
sst1.1
gene
0 2 4 6
Genes
sst1.1
Peaks
score
0.2
0.1
0.0
Links
36155000 36156000 36157000 36158000 36159000 36160000 36161000
chr15 position (bp)

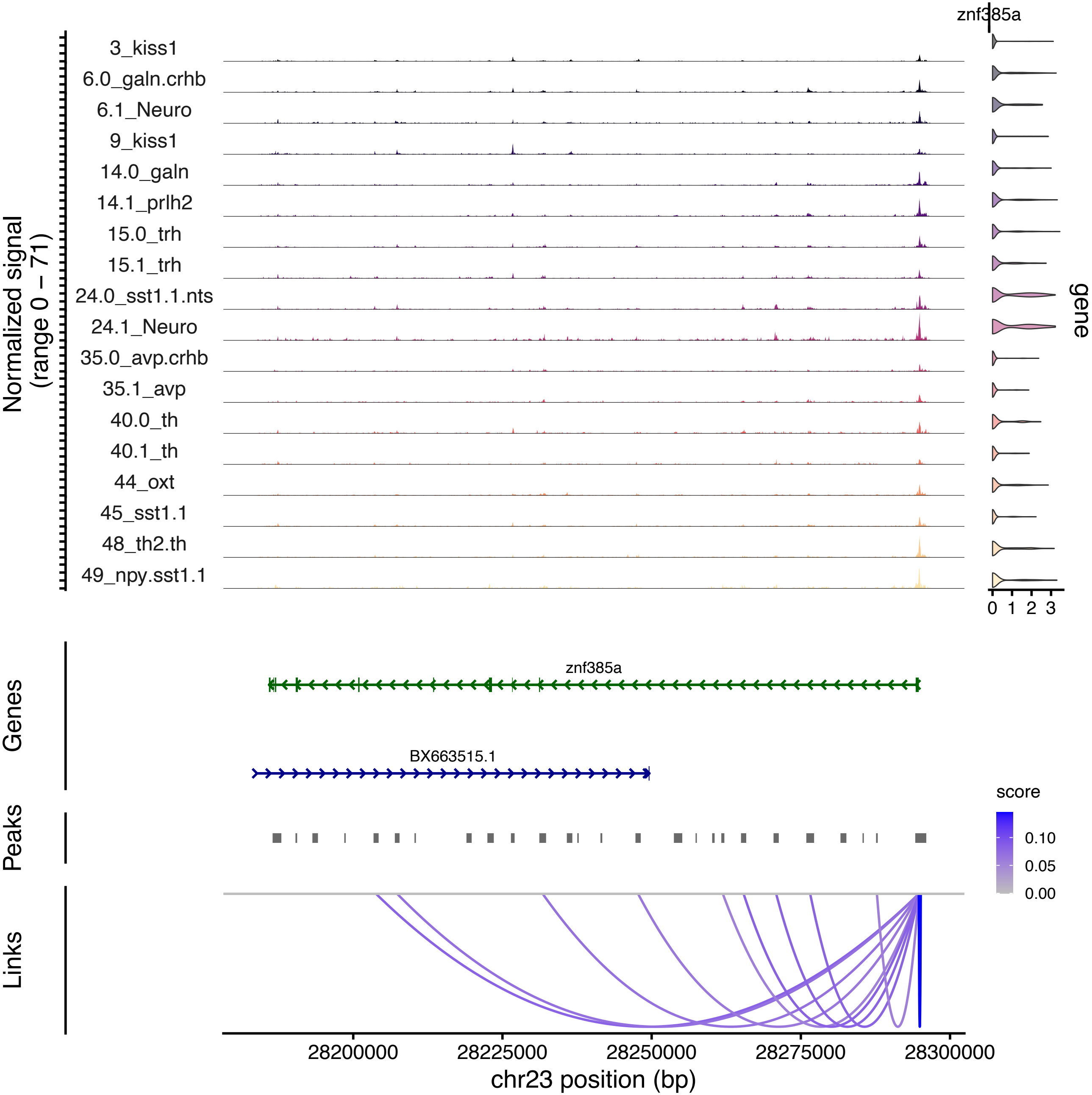

znf385a
Normalized signal
(range 0 – 71)
3_kiss1
6.0_galn.crhb
6.1_Neuro
9_kiss1
14.0_galn
14.1_prlh2
15.0_trh
15.1_trh
24.0_sst1.1.nts
24.1_Neuro
35.0_avp.crhb
35.1_avp
40.0_th
40.1_th
44_oxt
45_sst1.1
48_th2.th
49_npy.sst1.1
gene
0 1 2 3
Genes
znf385a
BX663515.1
Peaks
Links
score
0.10
0.05
0.00
28200000 28225000 28250000 28275000 28300000
chr23 position (bp)

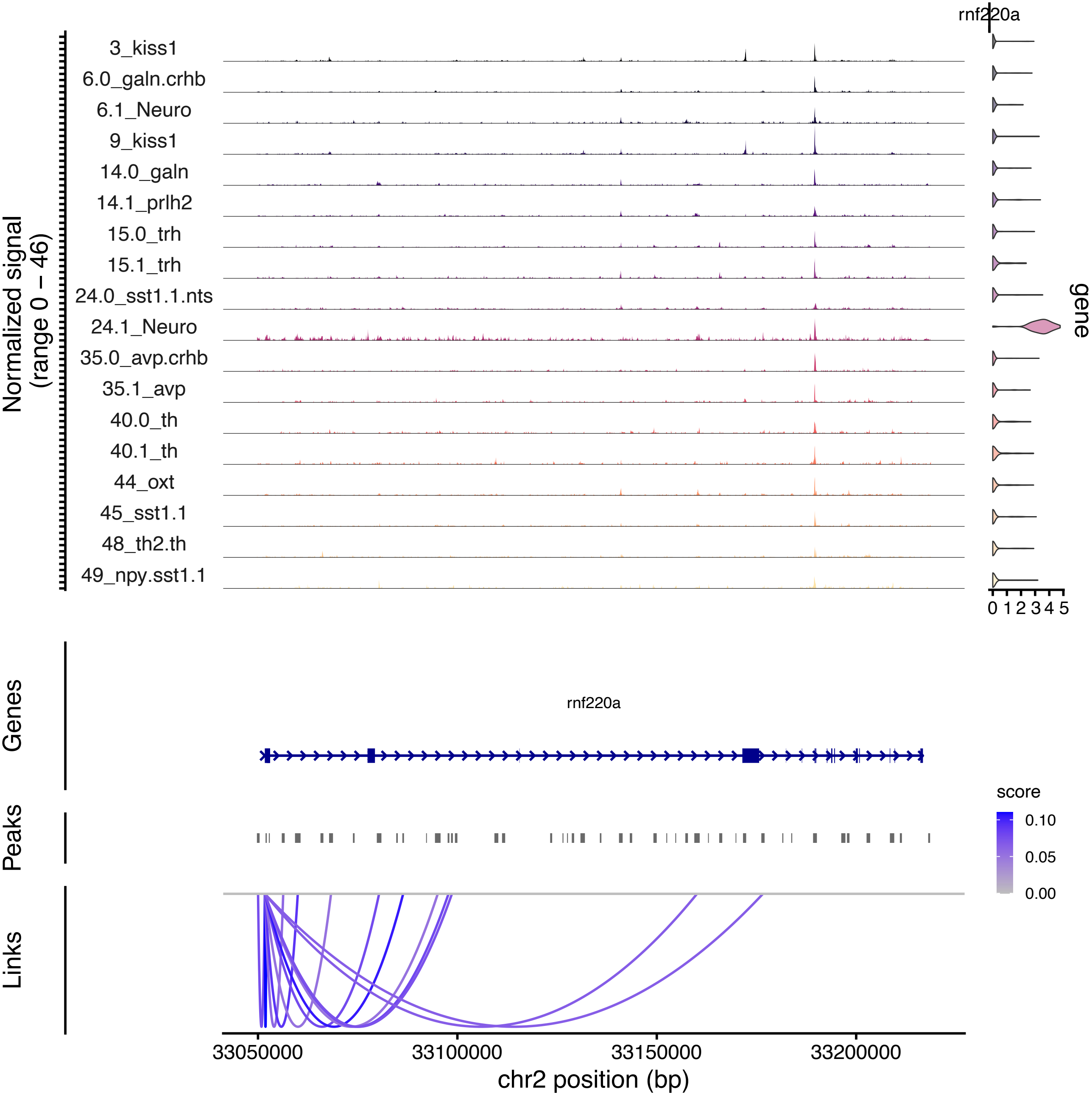

rnf220a
Normalized signal
(range 0 – 46)
3_kiss1
6.0_galn.crhb
6.1_Neuro
9_kiss1
14.0_galn
14.1_prlh2
15.0_trh
15.1_trh
24.0_sst1.1.nts
24.1_Neuro
35.0_avp.crhb
35.1_avp
40.0_th
40.1_th
44_oxt
45_sst1.1
48_th2.th
49_npy.sst1.1
gene
0 1 2 3 4 5
Genes
rnf220a
Peaks
score
0.10
0.05
0.00
Links
33050000
33100000
33150000
33200000
chr2 position (bp)

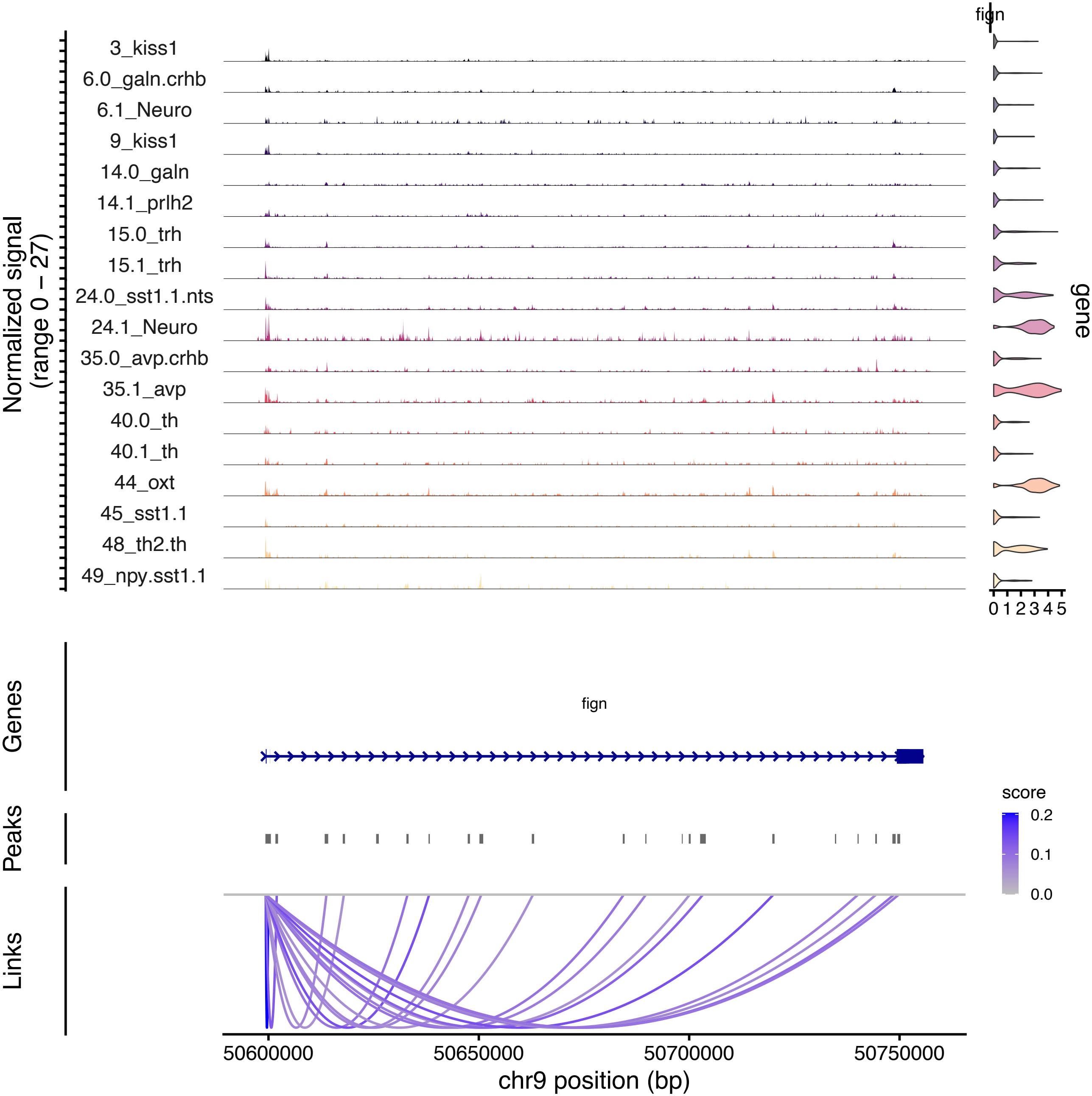

fign
Normalized signal
(range 0 – 27)
3_kiss1
6.0_galn.crhb
6.1_Neuro
9_kiss1
14.0_galn
14.1_prlh2
15.0_trh
15.1_trh
24.0_sst1.1.nts
24.1_Neuro
35.0_avp.crhb
35.1_avp
40.0_th
40.1_th
44_oxt
45_sst1.1
48_th2.th
49_npy.sst1.1
gene
0 1 2 3 4 5
Genes
fign
Peaks
score
0.2
0.1
0.0
Links
50600000
50650000
50700000
50750000
chr9 position (bp)

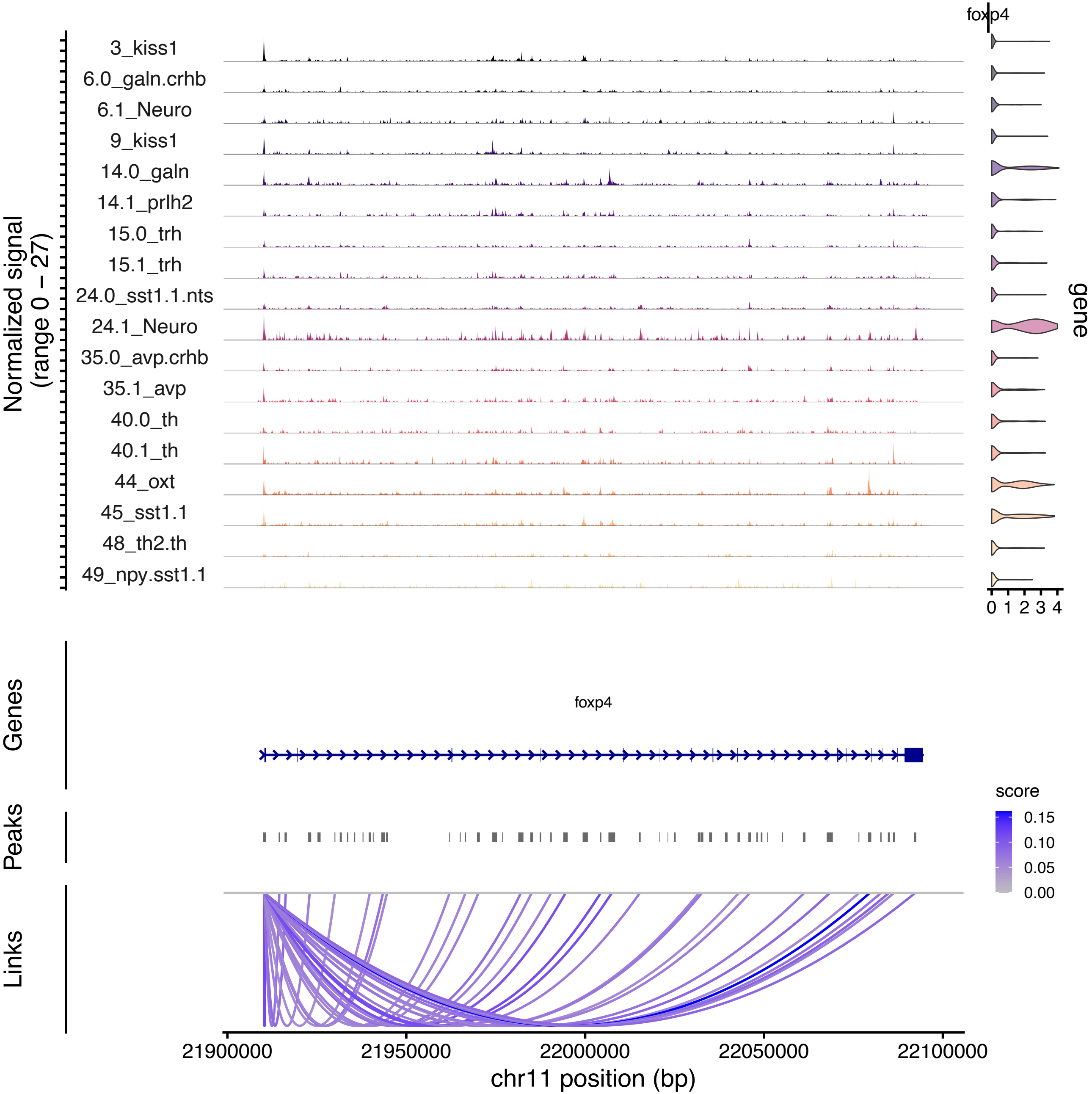

foxp4
Normalized signal
(range 0 – 27)
3_kiss1
6.0_galn.crhb
6.1_Neuro
9_kiss1
14.0_galn
14.1_prlh2
15.0_trh
15.1_trh
24.0_sst1.1.nts
24.1_Neuro
35.0_avp.crhb
35.1_avp
40.0_th
40.1_th
44_oxt
45_sst1.1
48_th2.th
49_npy.sst1.1
gene
0 1 2 3 4
Genes
foxp4
Peaks
score
0.15
0.10
0.05
0.00
Links
21900000 21950000 22000000 22050000 22100000
chr11 position (bp)

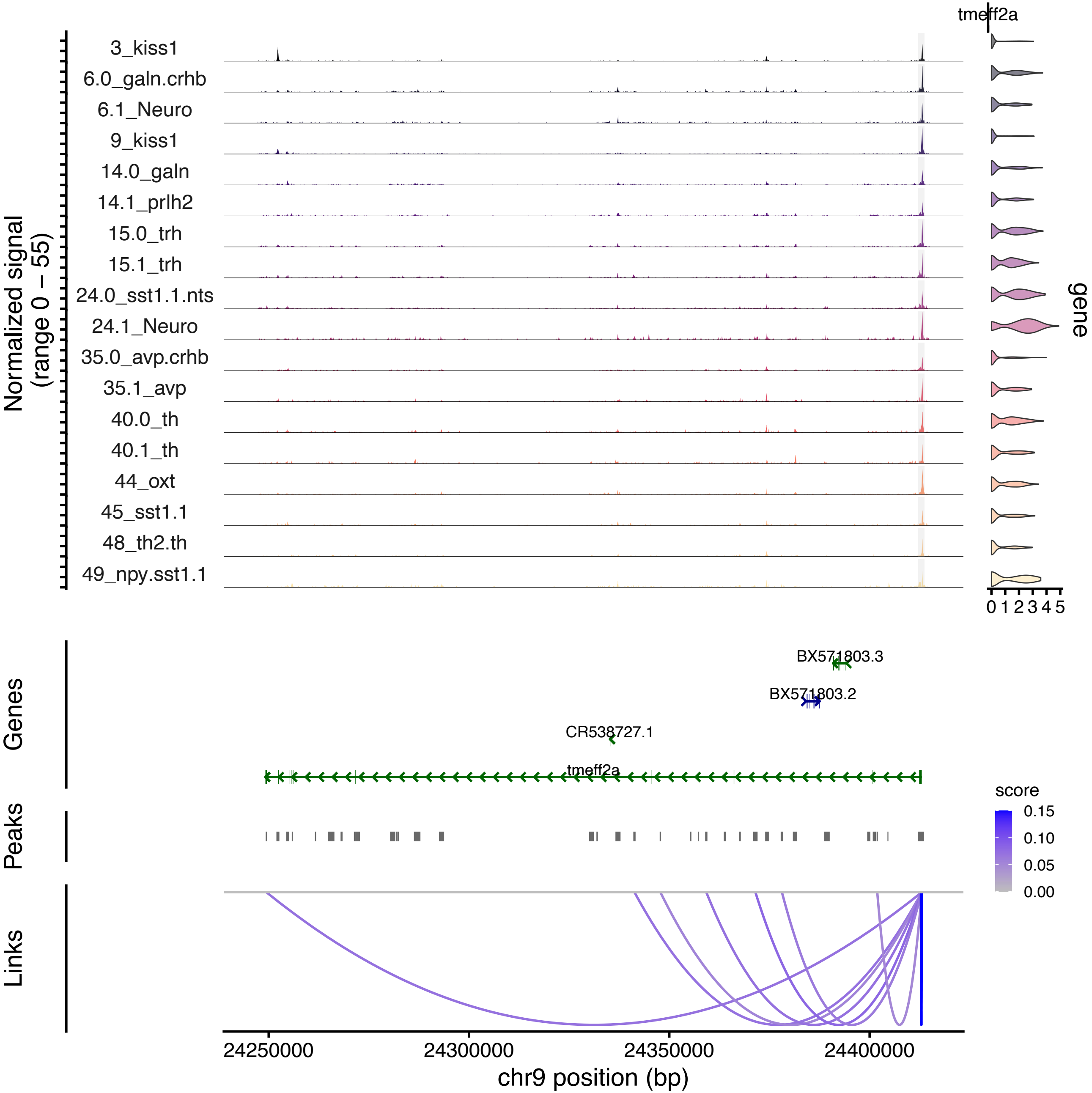

tmeff2a
Normalized signal
(range 0 – 55)
3_kiss1
6.0_galn.crhb
6.1_Neuro
9_kiss1
14.0_galn
14.1_prlh2
15.0_trh
15.1_trh
24.0_sst1.1.nts
24.1_Neuro
35.0_avp.crhb
35.1_avp
40.0_th
40.1_th
44_oxt
45_sst1.1
48_th2.th
49_npy.sst1.1
gene
0 1 2 3 4 5
Genes
BX571803.3
BX571803.2
CR538727.1
tmeff2a
Peaks
score
0.15
0.10
0.05
0.00
Links
24250000
24300000
24350000
24400000
chr9 position (bp)

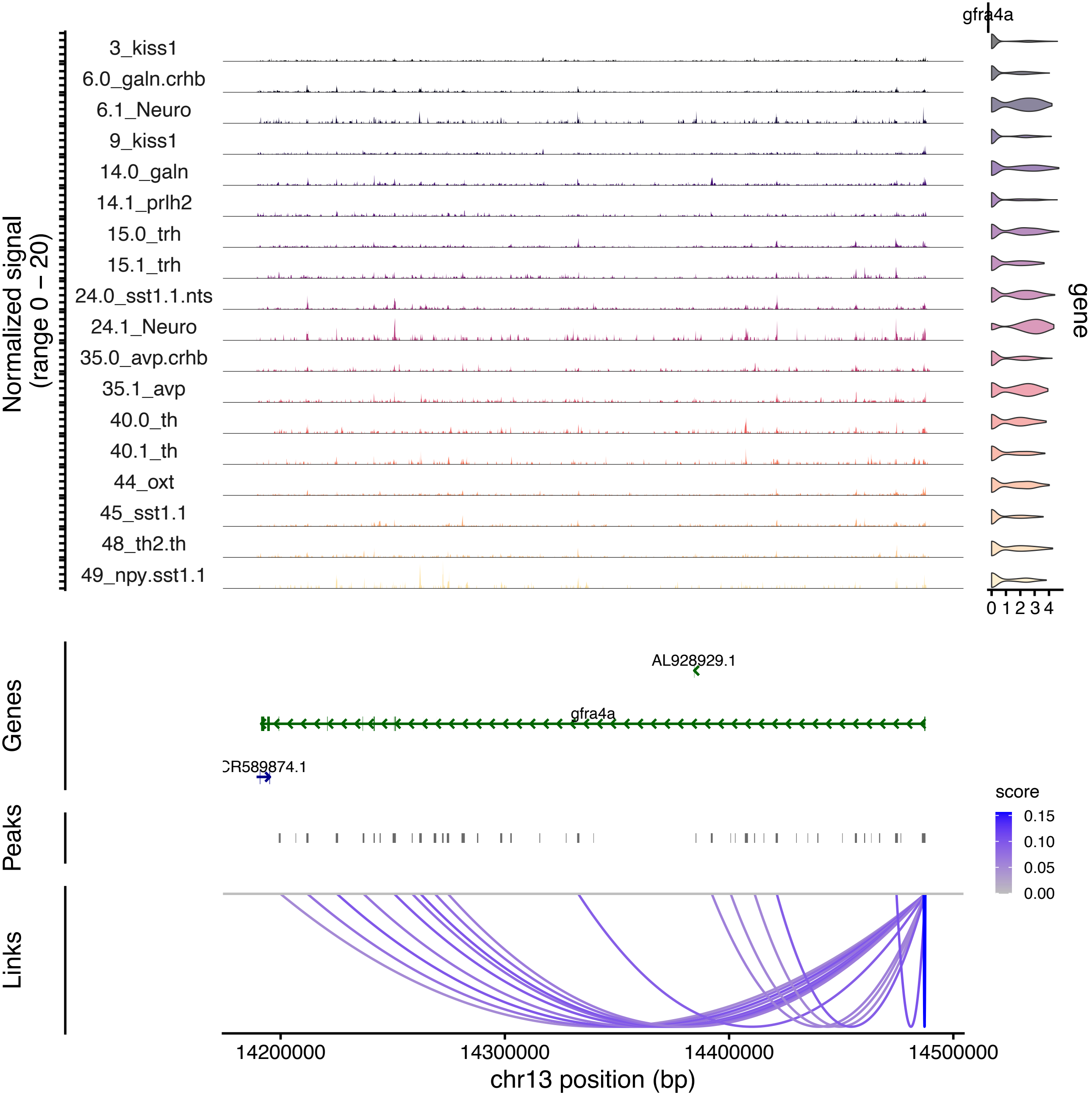

gfra4a
Normalized signal
(range 0 – 20)
3_kiss1
6.0_galn.crhb
6.1_Neuro
9_kiss1
14.0_galn
14.1_prlh2
15.0_trh
15.1_trh
24.0_sst1.1.nts
24.1_Neuro
35.0_avp.crhb
35.1_avp
40.0_th
40.1_th
44_oxt
45_sst1.1
48_th2.th
49_npy.sst1.1
gene
0 1 2 3 4
Genes
AL928929.1
gfra4a
CR589874.1
Peaks
score
0.15
0.10
0.05
0.00
Links
14200000
14300000
14400000
14500000
chr13 position (bp)

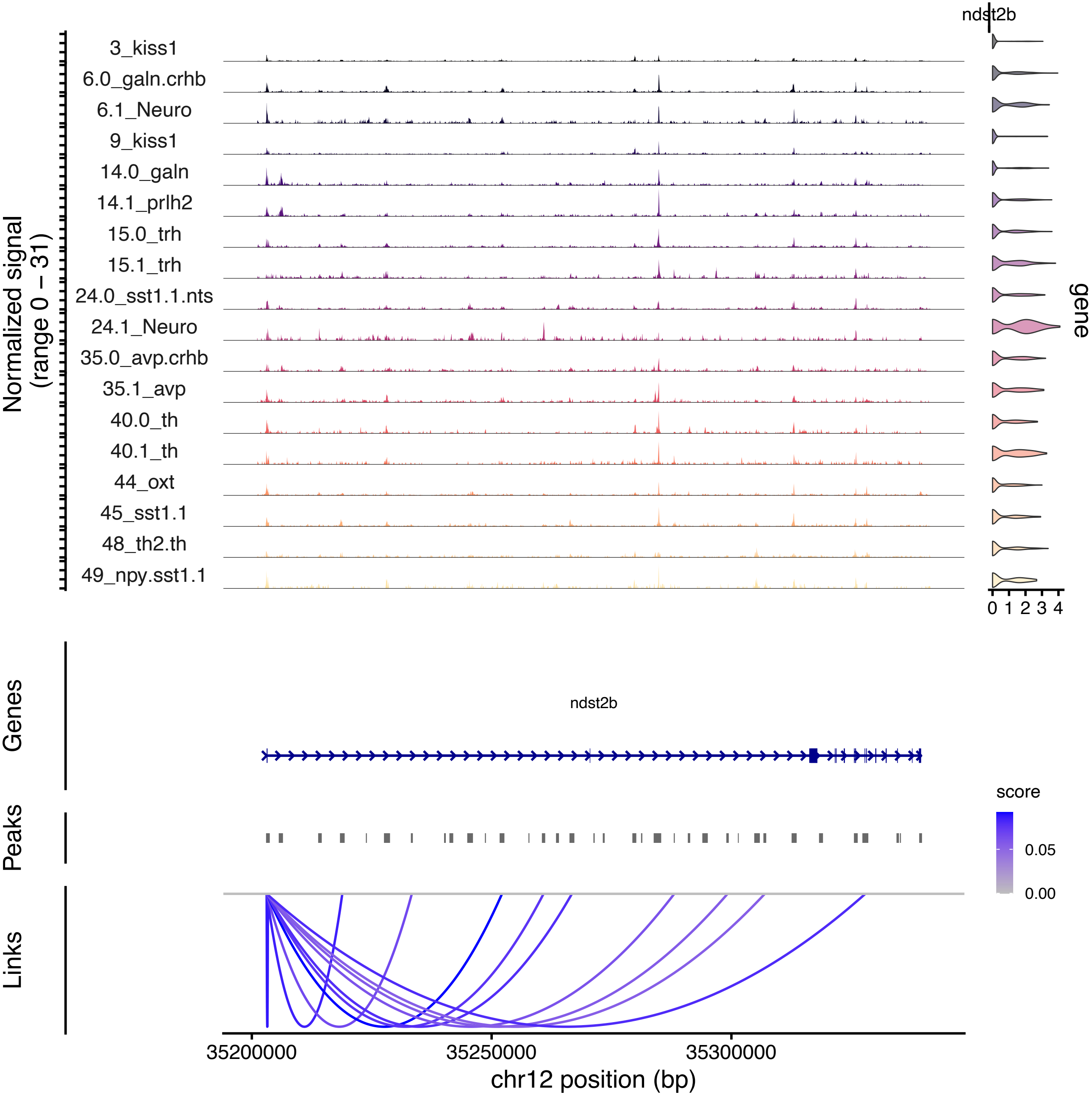

ndst2b
Normalized signal
(range 0 – 31)
3_kiss1
6.0_galn.crhb
6.1_Neuro
9_kiss1
14.0_galn
14.1_prlh2
15.0_trh
15.1_trh
24.0_sst1.1.nts
24.1_Neuro
35.0_avp.crhb
35.1_avp
40.0_th
40.1_th
44_oxt
45_sst1.1
48_th2.th
49_npy.sst1.1
gene
0 1 2 3 4
Genes
ndst2b
Peaks
Links
score
0.05
0.00
35200000
35250000
35300000
chr12 position (bp)

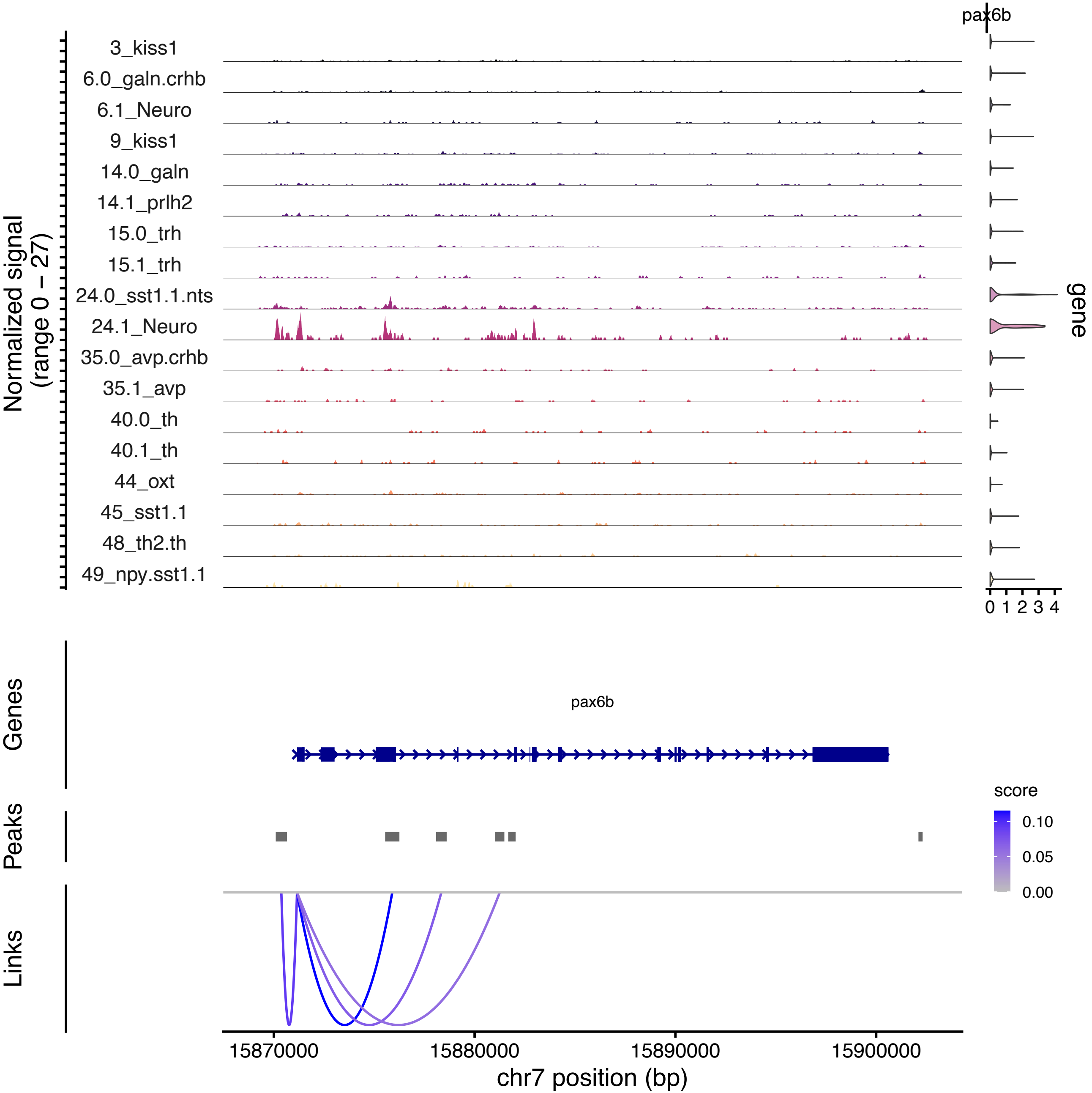

pax6b
Normalized signal
(range 0 – 27)
3_kiss1
6.0_galn.crhb
6.1_Neuro
9_kiss1
14.0_galn
14.1_prlh2
15.0_trh
15.1_trh
24.0_sst1.1.nts
24.1_Neuro
35.0_avp.crhb
35.1_avp
40.0_th
40.1_th
44_oxt
45_sst1.1
48_th2.th
49_npy.sst1.1
gene
0 1 2 3 4
Genes
pax6b
Peaks
score
0.10
0.05
0.00
Links
15870000 15880000 15890000 15900000
chr7 position (bp)

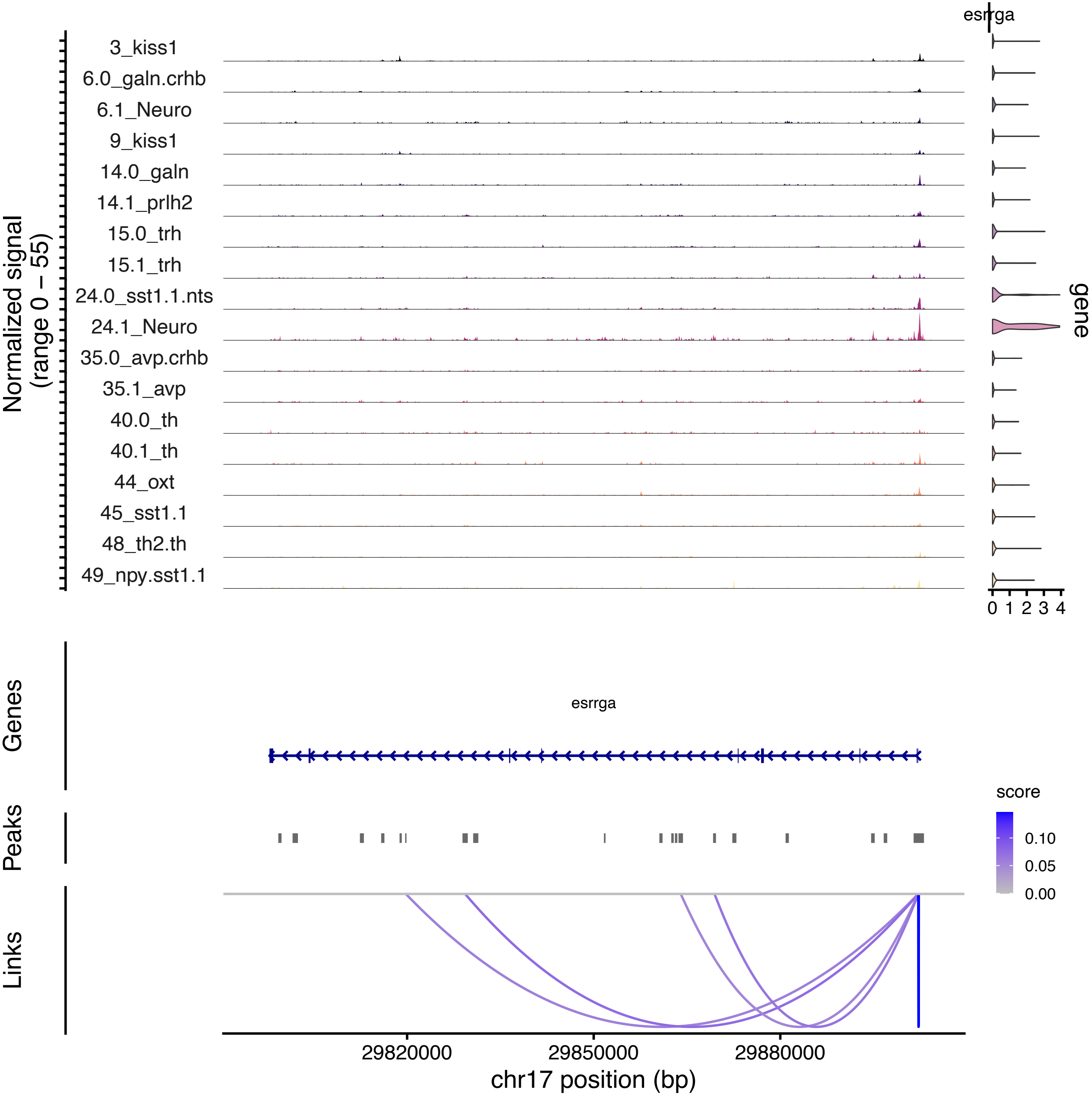

esrrga
Normalized signal
(range 0 – 55)
3_kiss1
6.0_galn.crhb
6.1_Neuro
9_kiss1
14.0_galn
14.1_prlh2
15.0_trh
15.1_trh
24.0_sst1.1.nts
24.1_Neuro
35.0_avp.crhb
35.1_avp
40.0_th
40.1_th
44_oxt
45_sst1.1
48_th2.th
49_npy.sst1.1
gene
0 1 2 3 4
Genes
esrrga
Peaks
score
0.10
0.05
0.00
Links
29820000
29850000
29880000
chr17 position (bp)

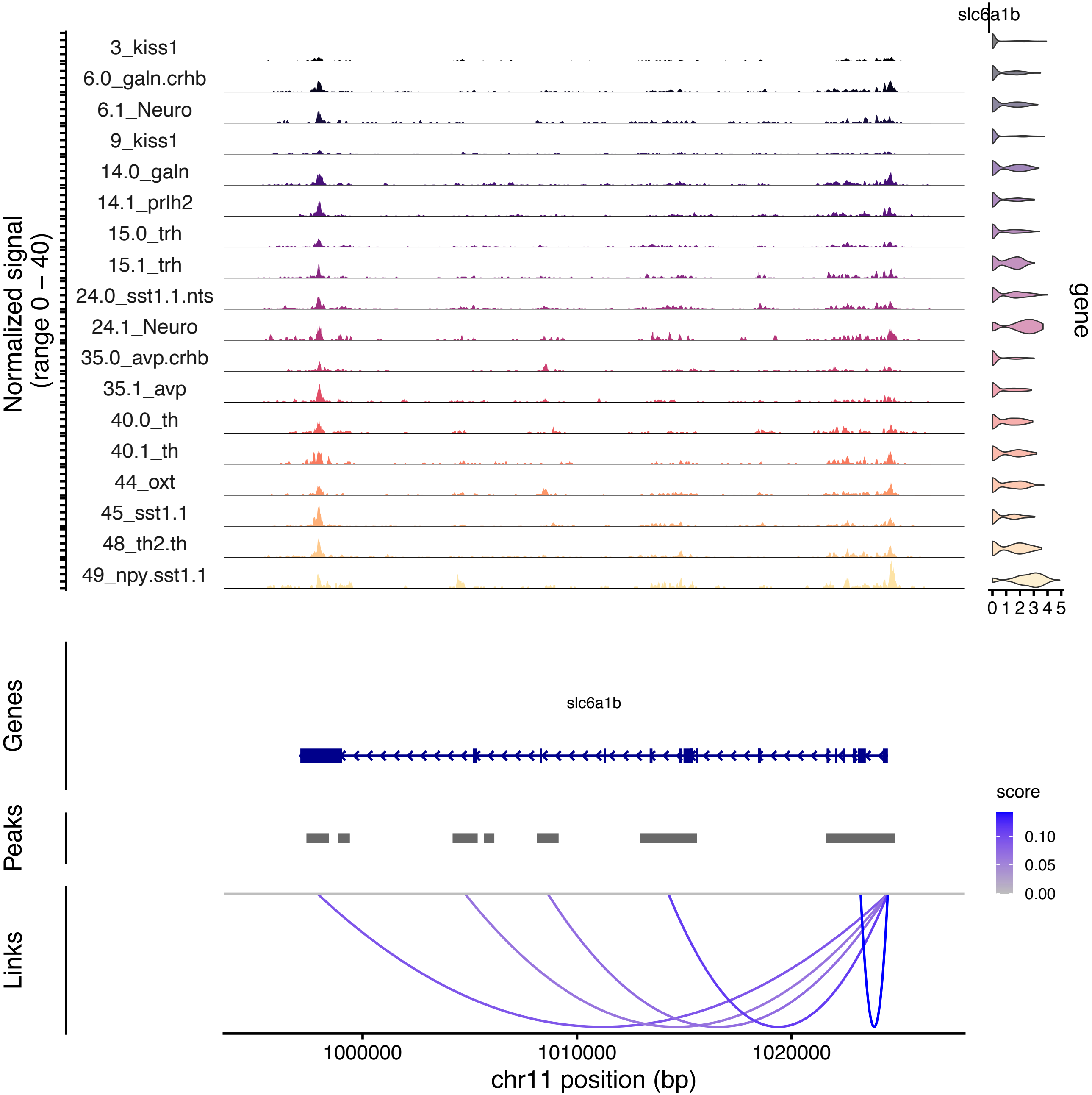

slc6a1b
Normalized signal
(range 0 – 40)
3_kiss1
6.0_galn.crhb
6.1_Neuro
9_kiss1
14.0_galn
14.1_prlh2
15.0_trh
15.1_trh
24.0_sst1.1.nts
24.1_Neuro
35.0_avp.crhb
35.1_avp
40.0_th
40.1_th
44_oxt
45_sst1.1
48_th2.th
49_npy.sst1.1
gene
0 1 2 3 4 5
Genes
slc6a1b
Peaks
score
0.10
0.05
0.00
Links
1000000
1010000
1020000
chr11 position (bp)

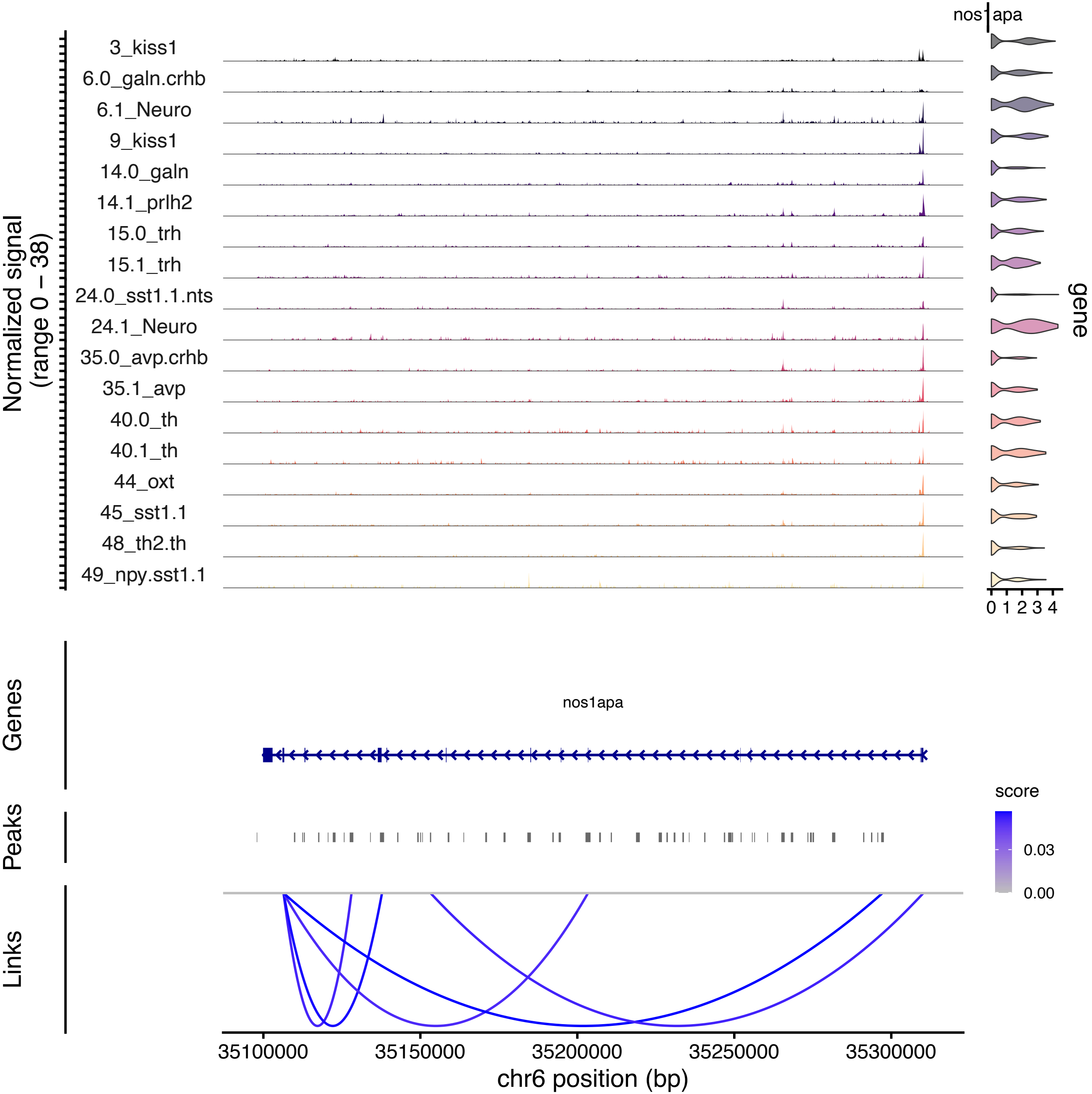

nos1apa
Normalized signal
(range 0 – 38)
3_kiss1
6.0_galn.crhb
6.1_Neuro
9_kiss1
14.0_galn
14.1_prlh2
15.0_trh
15.1_trh
24.0_sst1.1.nts
24.1_Neuro
35.0_avp.crhb
35.1_avp
40.0_th
40.1_th
44_oxt
45_sst1.1
48_th2.th
49_npy.sst1.1
gene
0 1 2 3 4
Genes
nos1apa
Peaks
score
0.03
0.00
Links
35100000
35150000
35200000
35250000
35300000
chr6 position (bp)

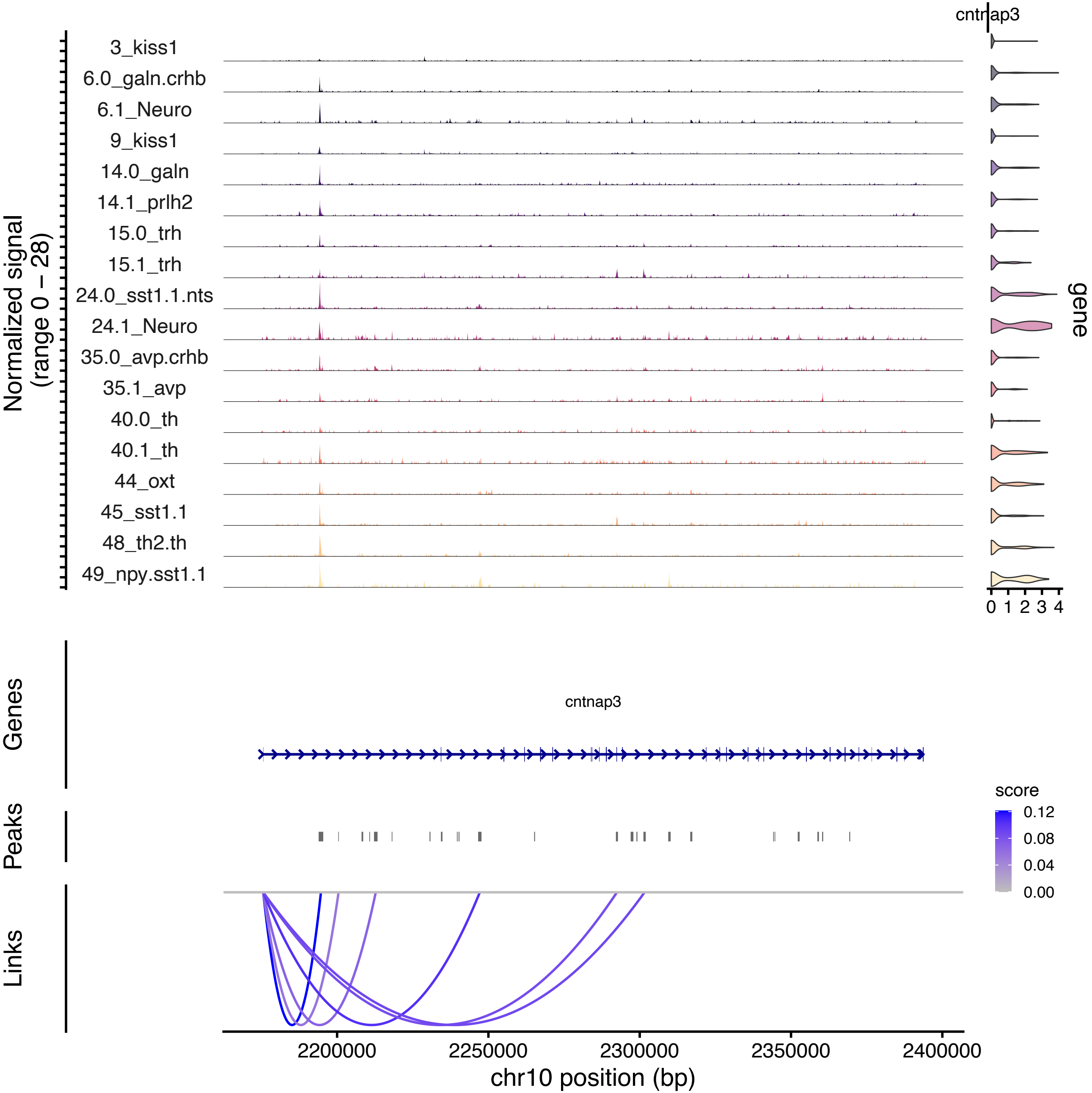

cntnap3
Normalized signal
(range 0 – 28)
3_kiss1
6.0_galn.crhb
6.1_Neuro
9_kiss1
14.0_galn
14.1_prlh2
15.0_trh
15.1_trh
24.0_sst1.1.nts
24.1_Neuro
35.0_avp.crhb
35.1_avp
40.0_th
40.1_th
44_oxt
45_sst1.1
48_th2.th
49_npy.sst1.1
gene
0 1 2 3 4
Genes
cntnap3
Peaks
score
0.12
0.08
0.04
0.00
Links
2200000
2250000
2300000
2350000
2400000
chr10 position (bp)

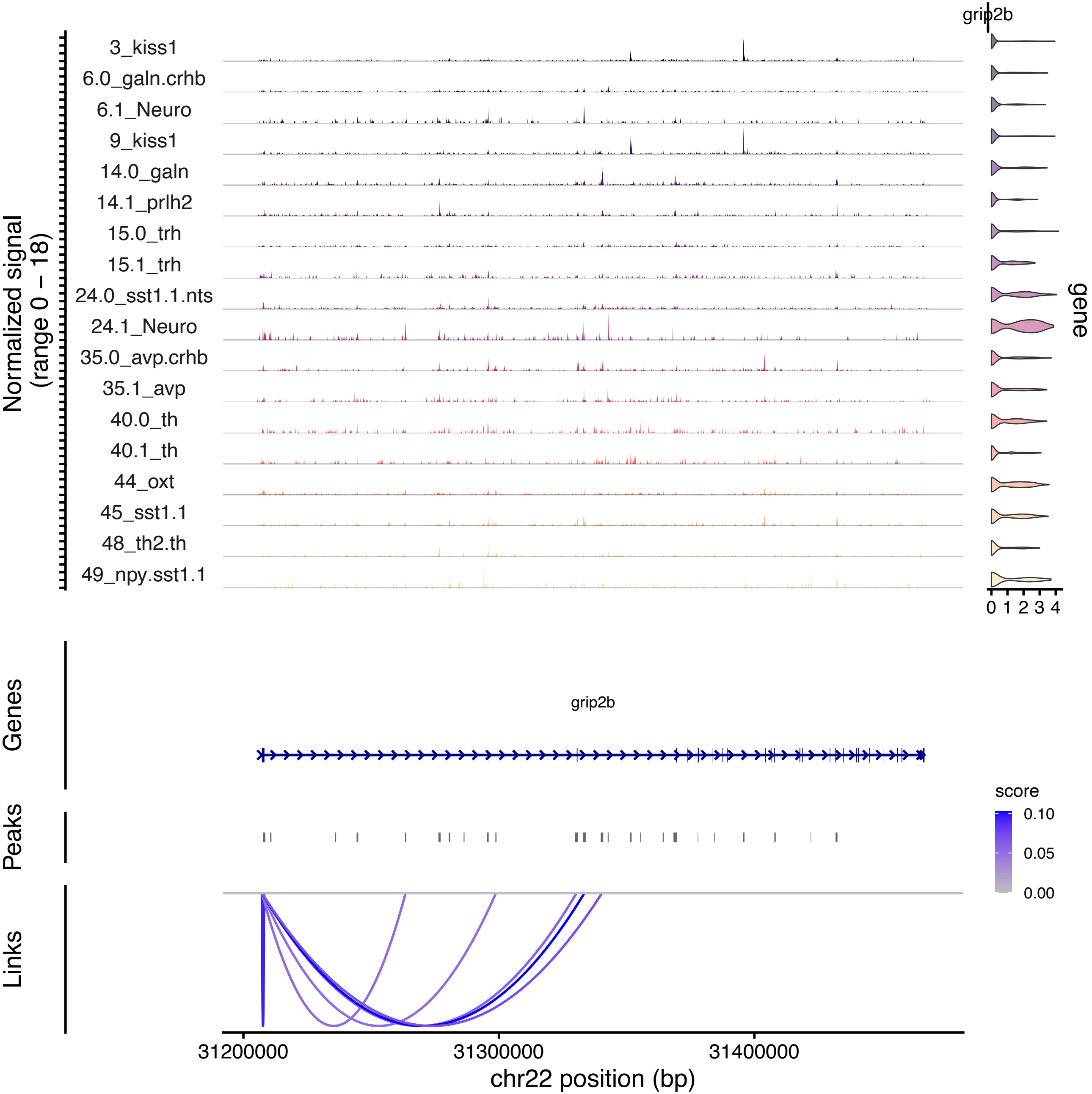

grip2b
Normalized signal
(range 0 – 18)
3_kiss1
6.0_galn.crhb
6.1_Neuro
9_kiss1
14.0_galn
14.1_prlh2
15.0_trh
15.1_trh
24.0_sst1.1.nts
24.1_Neuro
35.0_avp.crhb
35.1_avp
40.0_th
40.1_th
44_oxt
45_sst1.1
48_th2.th
49_npy.sst1.1
gene
0 1 2 3 4
Genes
grip2b
Peaks
Links
score
0.10
0.05
0.00
31200000
31300000
31400000
chr22 position (bp)

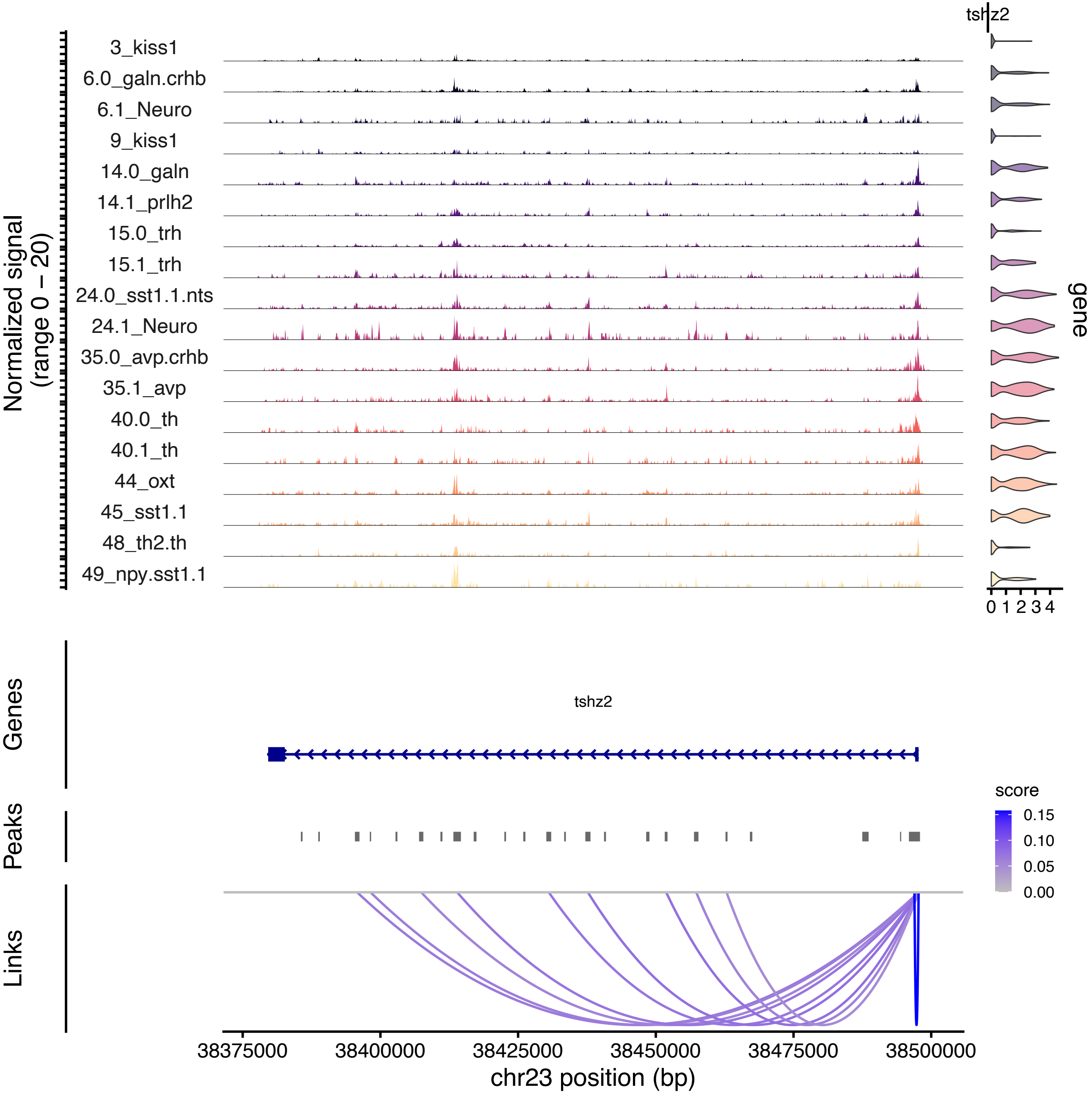

tshz2
Normalized signal
(range 0 – 20)
3_kiss1
6.0_galn.crhb
6.1_Neuro
9_kiss1
14.0_galn
14.1_prlh2
15.0_trh
15.1_trh
24.0_sst1.1.nts
24.1_Neuro
35.0_avp.crhb
35.1_avp
40.0_th
40.1_th
44_oxt
45_sst1.1
48_th2.th
49_npy.sst1.1
gene
0 1 2 3 4
Genes
tshz2
Peaks
score
0.15
0.10
0.05
0.00
Links
38375000 38400000 38425000 38450000 38475000 38500000
chr23 position (bp)

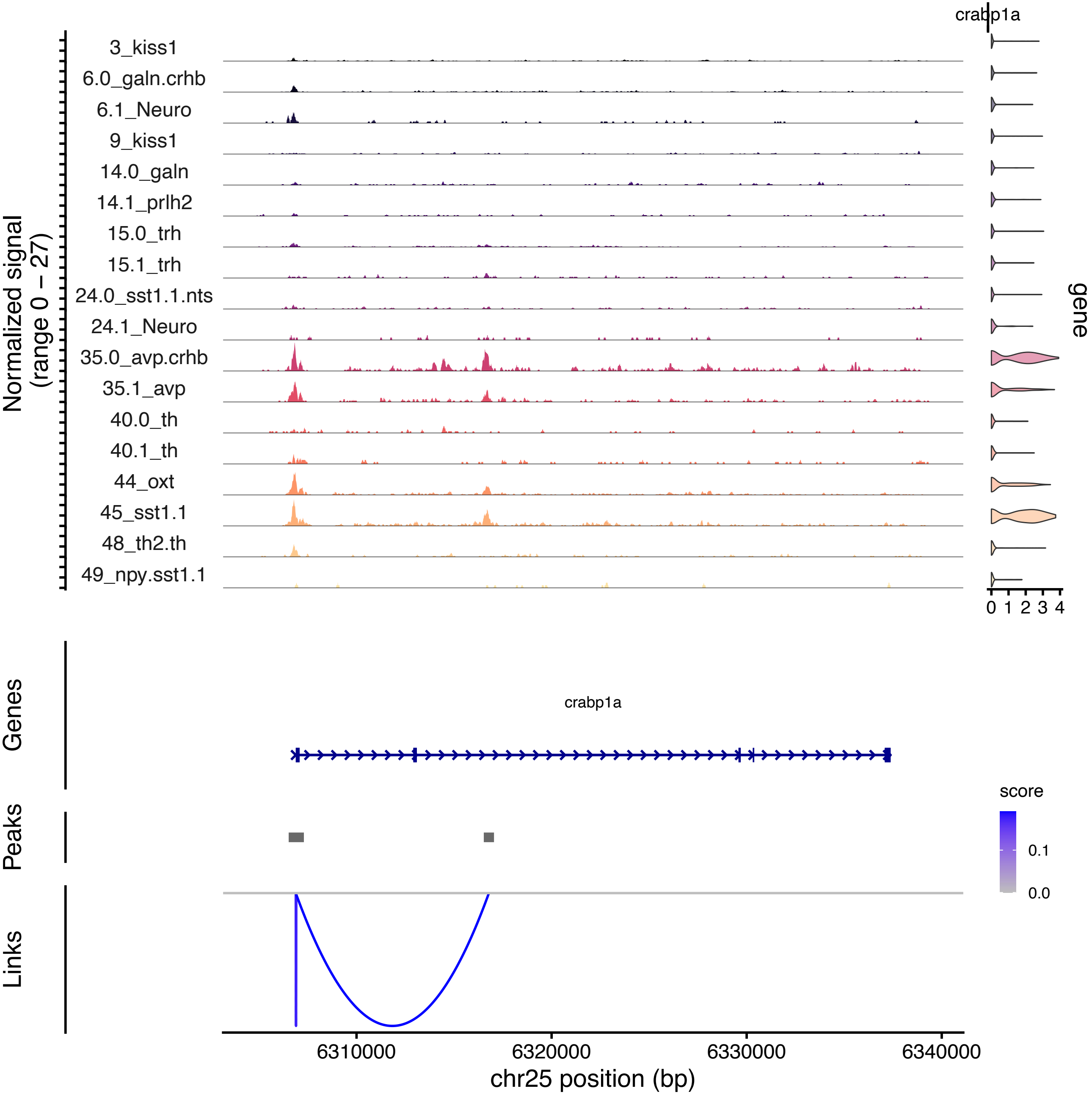

crabp1a
Normalized signal
(range 0 – 27)
3_kiss1
6.0_galn.crhb
6.1_Neuro
9_kiss1
14.0_galn
14.1_prlh2
15.0_trh
15.1_trh
24.0_sst1.1.nts
24.1_Neuro
35.0_avp.crhb
35.1_avp
40.0_th
40.1_th
44_oxt
45_sst1.1
48_th2.th
49_npy.sst1.1
gene
0 1 2 3 4
Genes
crabp1a
Peaks
Links
score
0.1
0.0
6310000 6320000 6330000 6340000
chr25 position (bp)

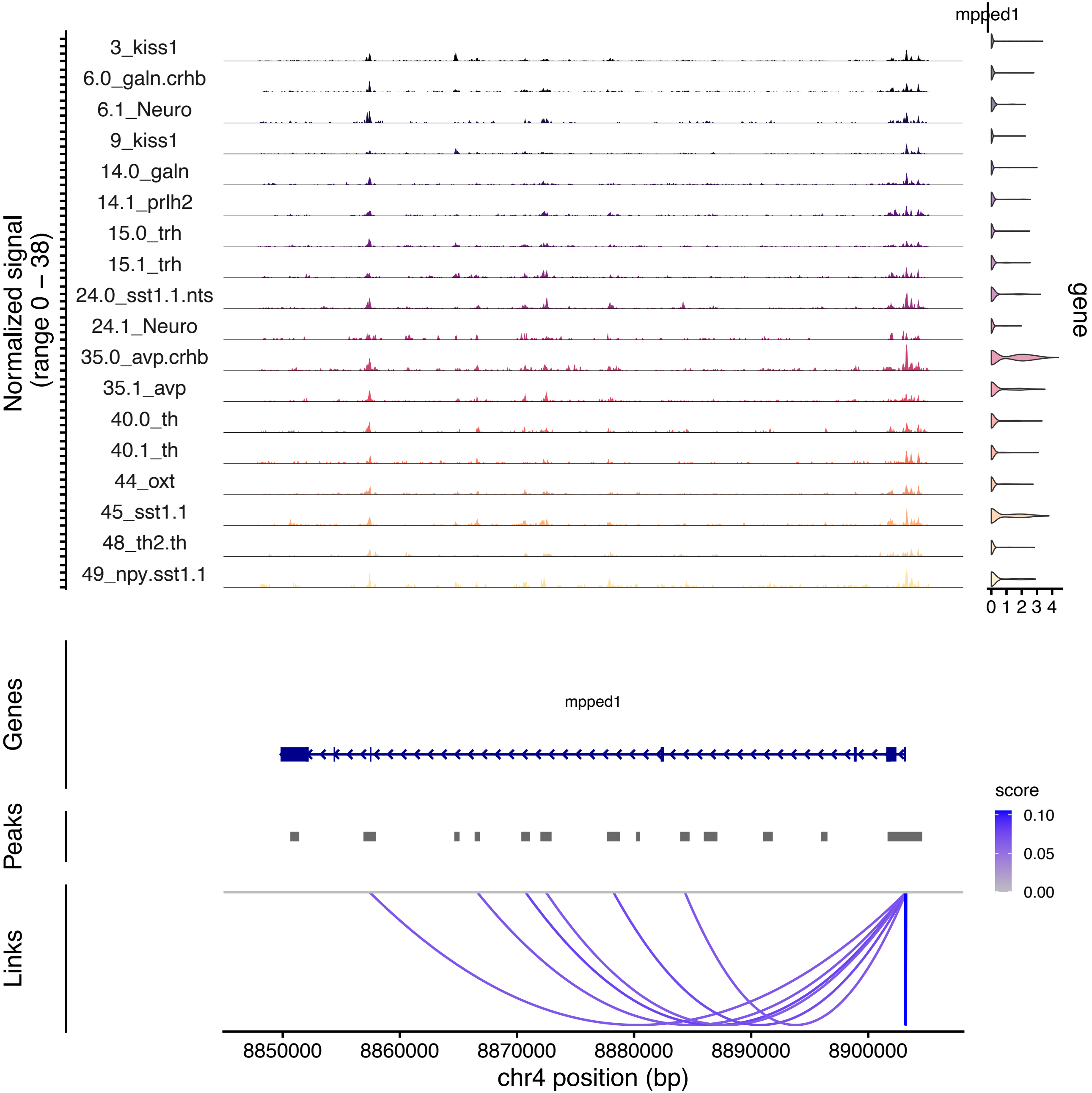

mpped1
Normalized signal
(range 0 – 38)
3_kiss1
6.0_galn.crhb
6.1_Neuro
9_kiss1
14.0_galn
14.1_prlh2
15.0_trh
15.1_trh
24.0_sst1.1.nts
24.1_Neuro
35.0_avp.crhb
35.1_avp
40.0_th
40.1_th
44_oxt
45_sst1.1
48_th2.th
49_npy.sst1.1
gene
0 1 2 3 4
Genes
mpped1
Peaks
score
0.10
0.05
0.00
Links
8850000
8860000
8870000
8880000
8890000
8900000
chr4 position (bp)

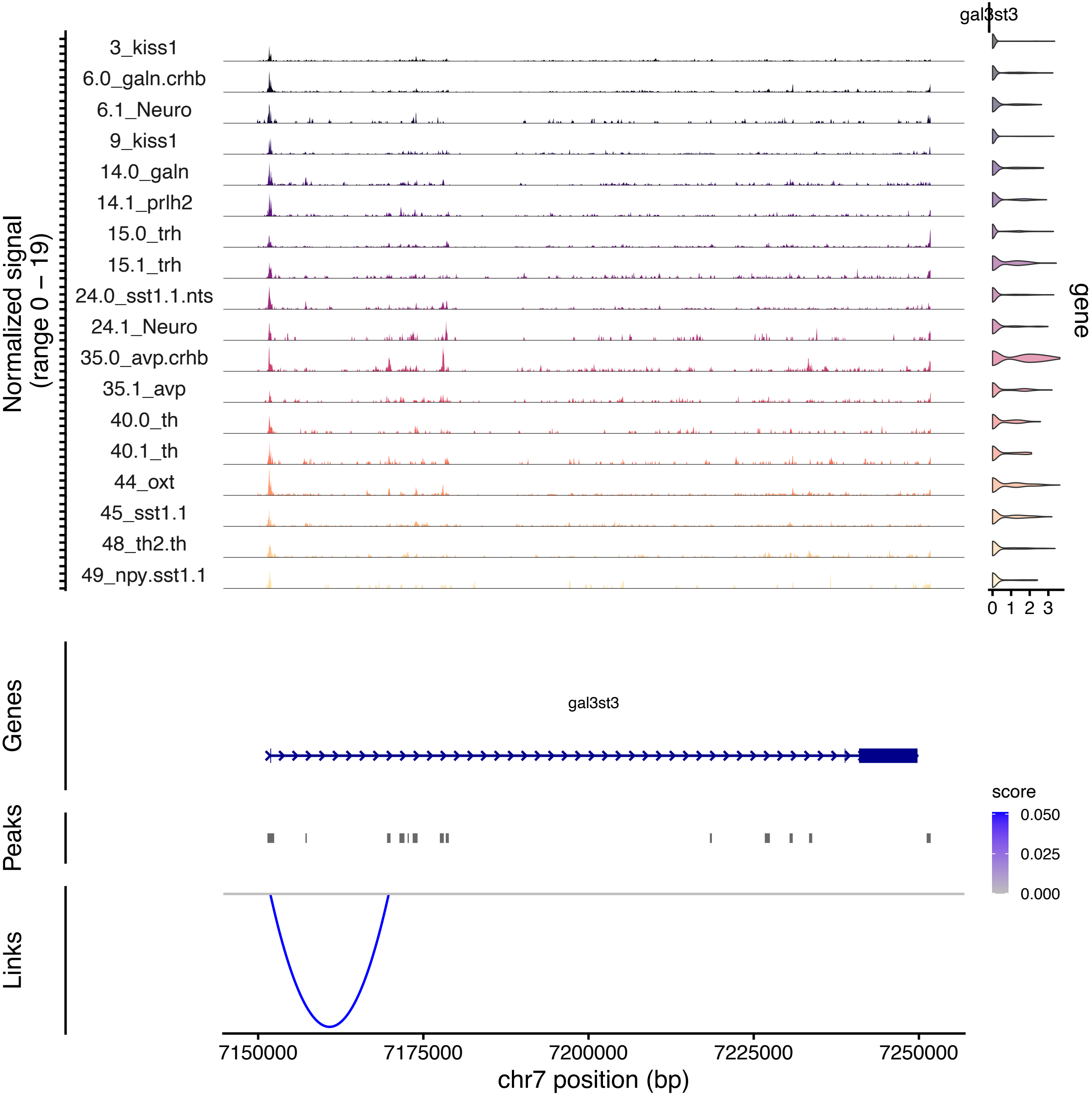

gal3st3
Normalized signal
(range 0 – 19)
3_kiss1
6.0_galn.crhb
6.1_Neuro
9_kiss1
14.0_galn
14.1_prlh2
15.0_trh
15.1_trh
24.0_sst1.1.nts
24.1_Neuro
35.0_avp.crhb
35.1_avp
40.0_th
40.1_th
44_oxt
45_sst1.1
48_th2.th
49_npy.sst1.1
gene
0 1 2 3
Genes
gal3st3
Peaks
score
0.050
0.025
0.000
Links
7150000 7175000 7200000 7225000 7250000
chr7 position (bp)

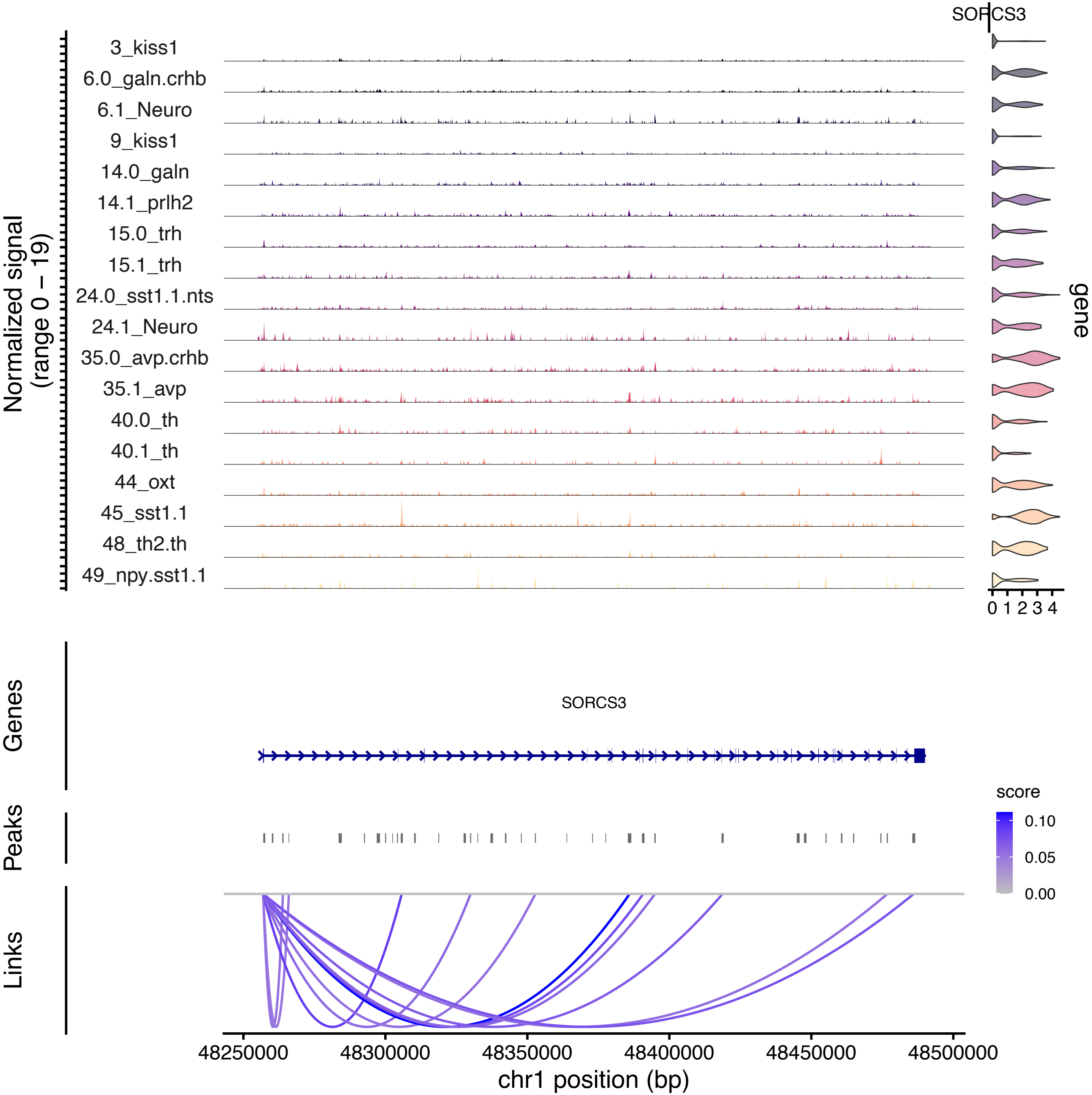

SORCS3
Normalized signal
(range 0 – 19)
3_kiss1
6.0_galn.crhb
6.1_Neuro
9_kiss1
14.0_galn
14.1_prlh2
15.0_trh
15.1_trh
24.0_sst1.1.nts
24.1_Neuro
35.0_avp.crhb
35.1_avp
40.0_th
40.1_th
44_oxt
45_sst1.1
48_th2.th
49_npy.sst1.1
gene
0 1 2 3 4
Genes
SORCS3
Peaks
Links
score
0.10
0.05
0.00
48250000 48300000 48350000 48400000 48450000 48500000
chr1 position (bp)

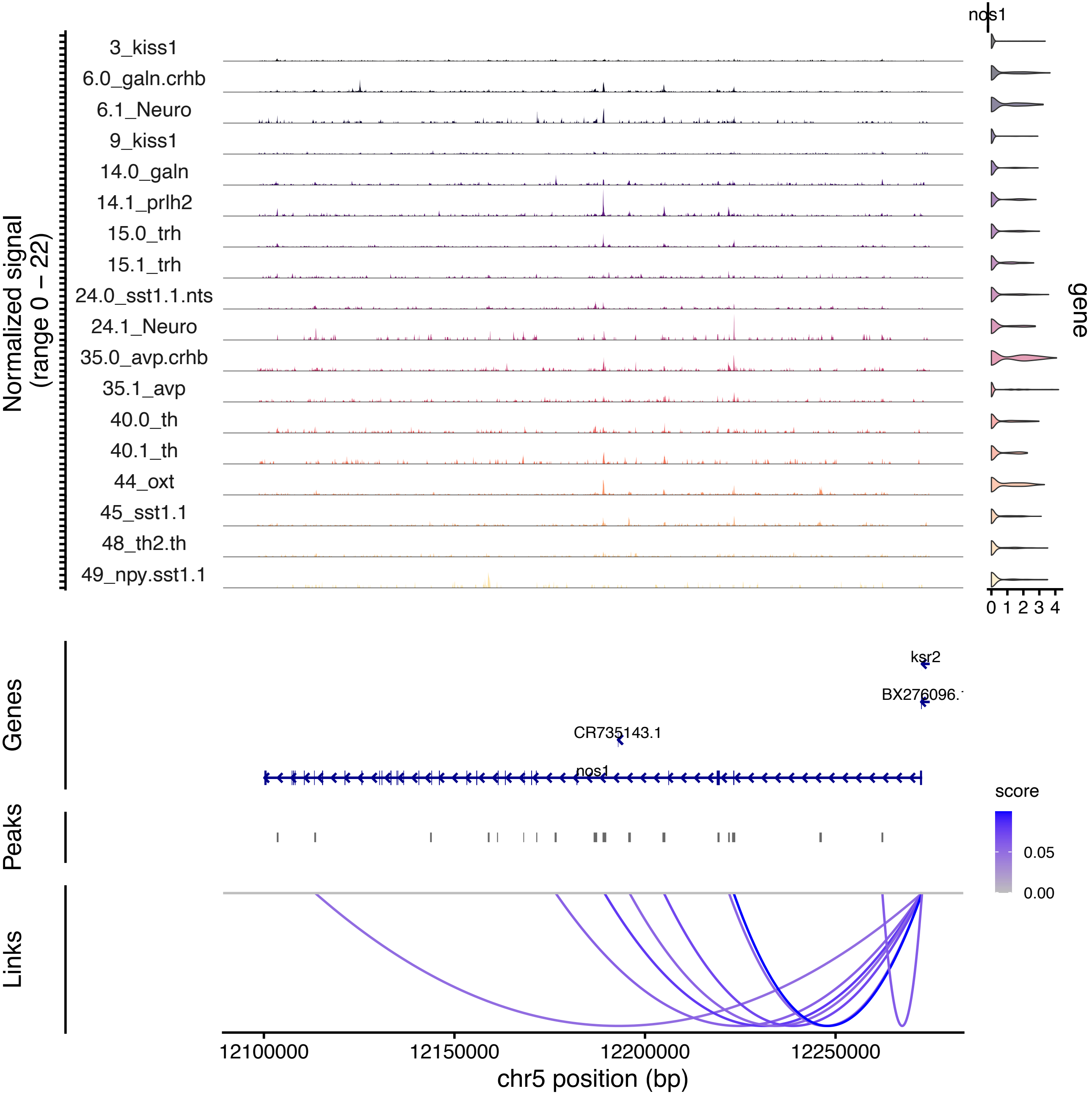

nos1
Normalized signal
(range 0 – 22)
3_kiss1
6.0_galn.crhb
6.1_Neuro
9_kiss1
14.0_galn
14.1_prlh2
15.0_trh
15.1_trh
24.0_sst1.1.nts
24.1_Neuro
35.0_avp.crhb
35.1_avp
40.0_th
40.1_th
44_oxt
45_sst1.1
48_th2.th
49_npy.sst1.1
gene
0 1 2 3 4
Genes
ksr2
BX276096.
CR735143.1
nos1
Peaks
score
0.05
0.00
Links
12100000
12150000
12200000
12250000
chr5 position (bp)

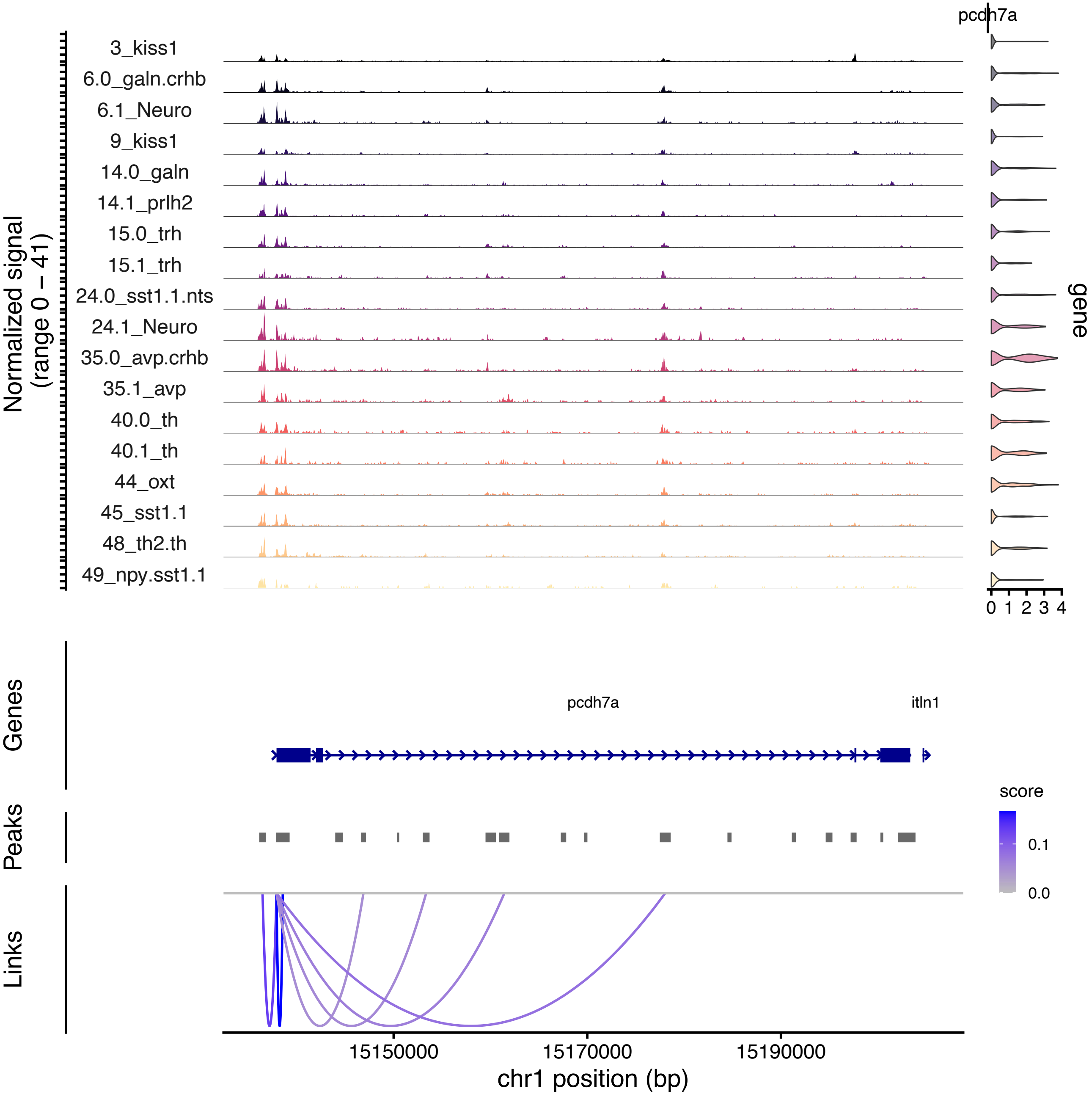

pcdh7a
Normalized signal
(range 0 – 41)
3_kiss1
6.0_galn.crhb
6.1_Neuro
9_kiss1
14.0_galn
14.1_prlh2
15.0_trh
15.1_trh
24.0_sst1.1.nts
24.1_Neuro
35.0_avp.crhb
35.1_avp
40.0_th
40.1_th
44_oxt
45_sst1.1
48_th2.th
49_npy.sst1.1
gene
0 1 2 3 4
Genes
pcdh7a
itln1
Peaks
score
0.1
0.0
Links
15150000
15170000
15190000
chr1 position (bp)

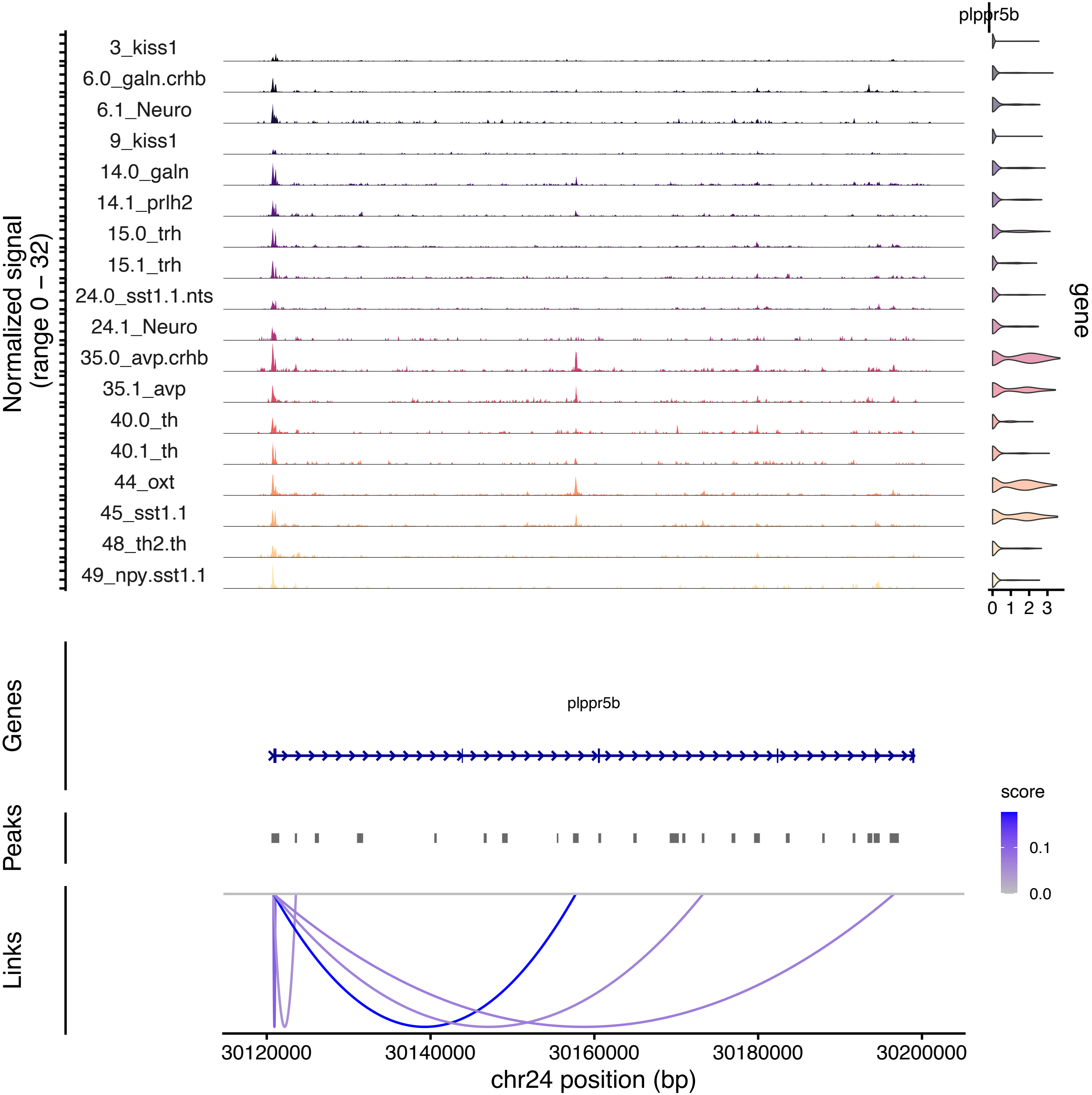

plppr5b
Normalized signal
(range 0 – 32)
3_kiss1
6.0_galn.crhb
6.1_Neuro
9_kiss1
14.0_galn
14.1_prlh2
15.0_trh
15.1_trh
24.0_sst1.1.nts
24.1_Neuro
35.0_avp.crhb
35.1_avp
40.0_th
40.1_th
44_oxt
45_sst1.1
48_th2.th
49_npy.sst1.1
gene
0 1 2 3
Genes
plppr5b
Peaks
score
0.1
0.0
Links
30120000 30140000 30160000 30180000 30200000
chr24 position (bp)

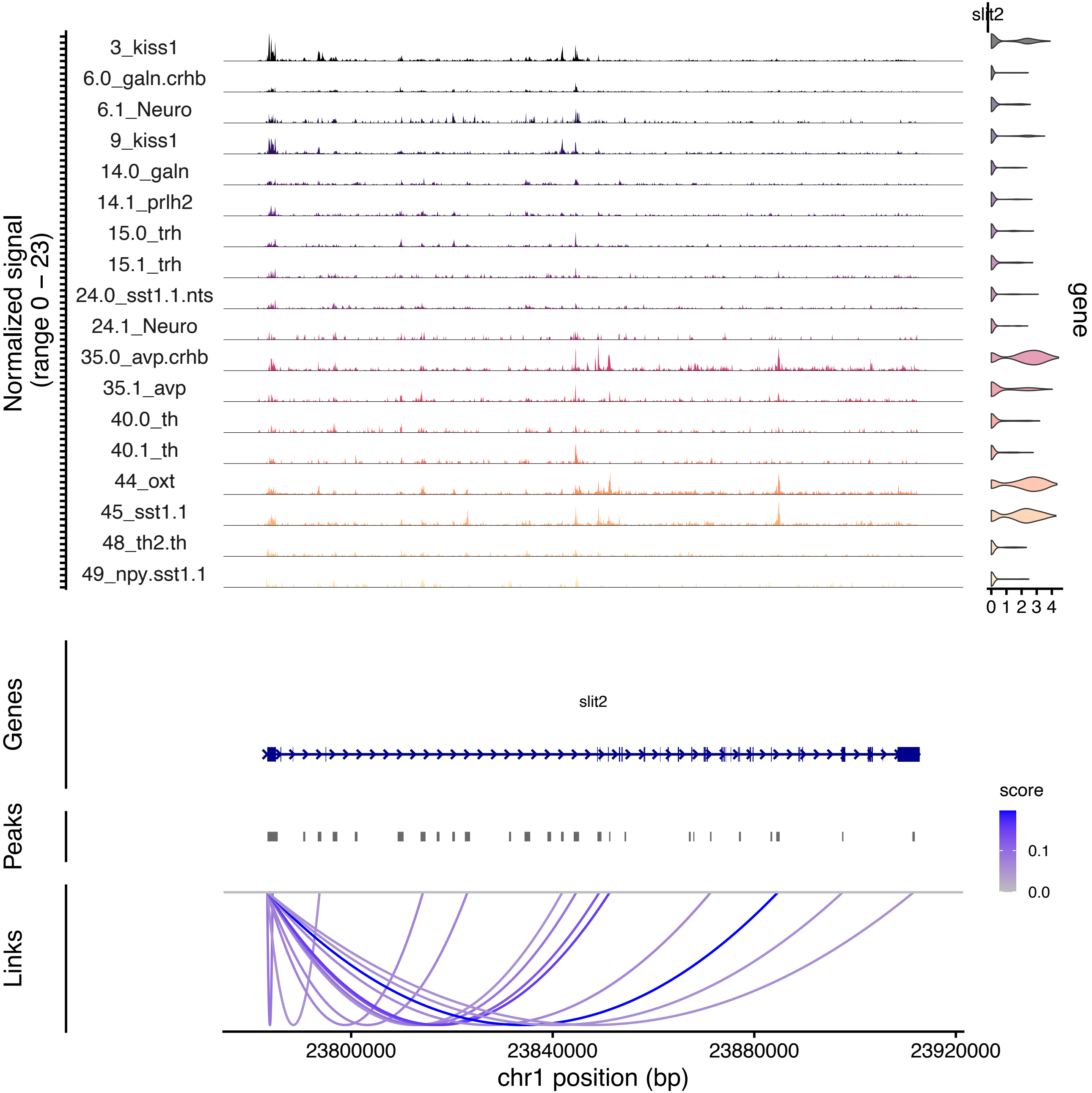

Normalized signal
(range 0 – 23)
3_kiss1
6.0_galn.crhb
6.1_Neuro
9_kiss1
14.0_galn
14.1_prlh2
15.0_trh
15.1_trh
24.0_sst1.1.nts
24.1_Neuro
35.0_avp.crhb
35.1_avp
40.0_th
40.1_th
44_oxt
45_sst1.1
48_th2.th
49_npy.sst1.1
slit2
gene
0 1 2 3 4
Genes
slit2
Peaks
Links
score
0.1
0.0
23800000
23840000
23880000
23920000
chr1 position (bp)

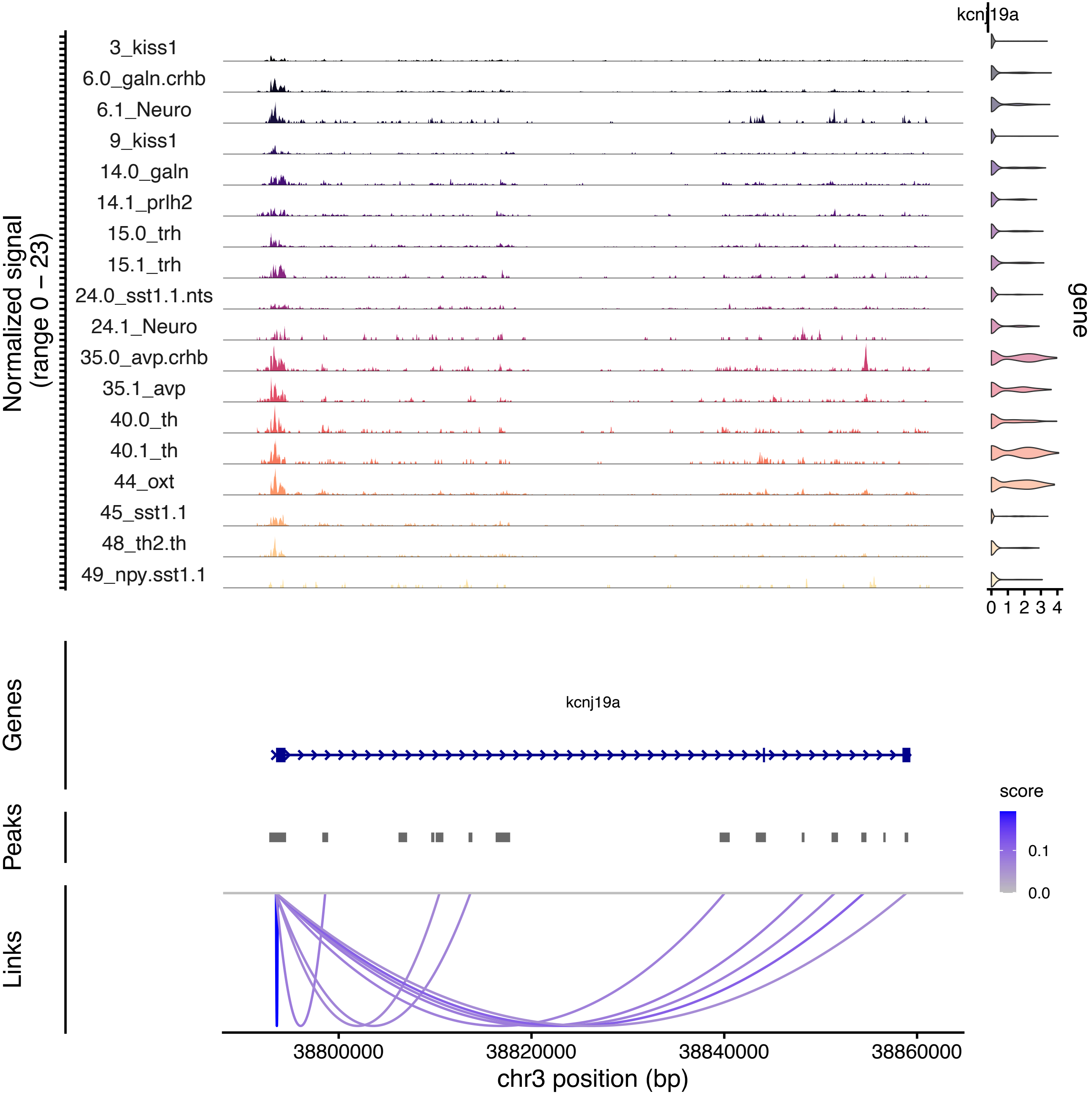

kcnj19a
Normalized signal
(range 0 – 23)
3_kiss1
6.0_galn.crhb
6.1_Neuro
9_kiss1
14.0_galn
14.1_prlh2
15.0_trh
15.1_trh
24.0_sst1.1.nts
24.1_Neuro
35.0_avp.crhb
35.1_avp
40.0_th
40.1_th
44_oxt
45_sst1.1
48_th2.th
49_npy.sst1.1
gene
0 1 2 3 4
Genes
kcnj19a
Peaks
Links
score
0.1
0.0
38800000 38820000 38840000 38860000
chr3 position (bp)

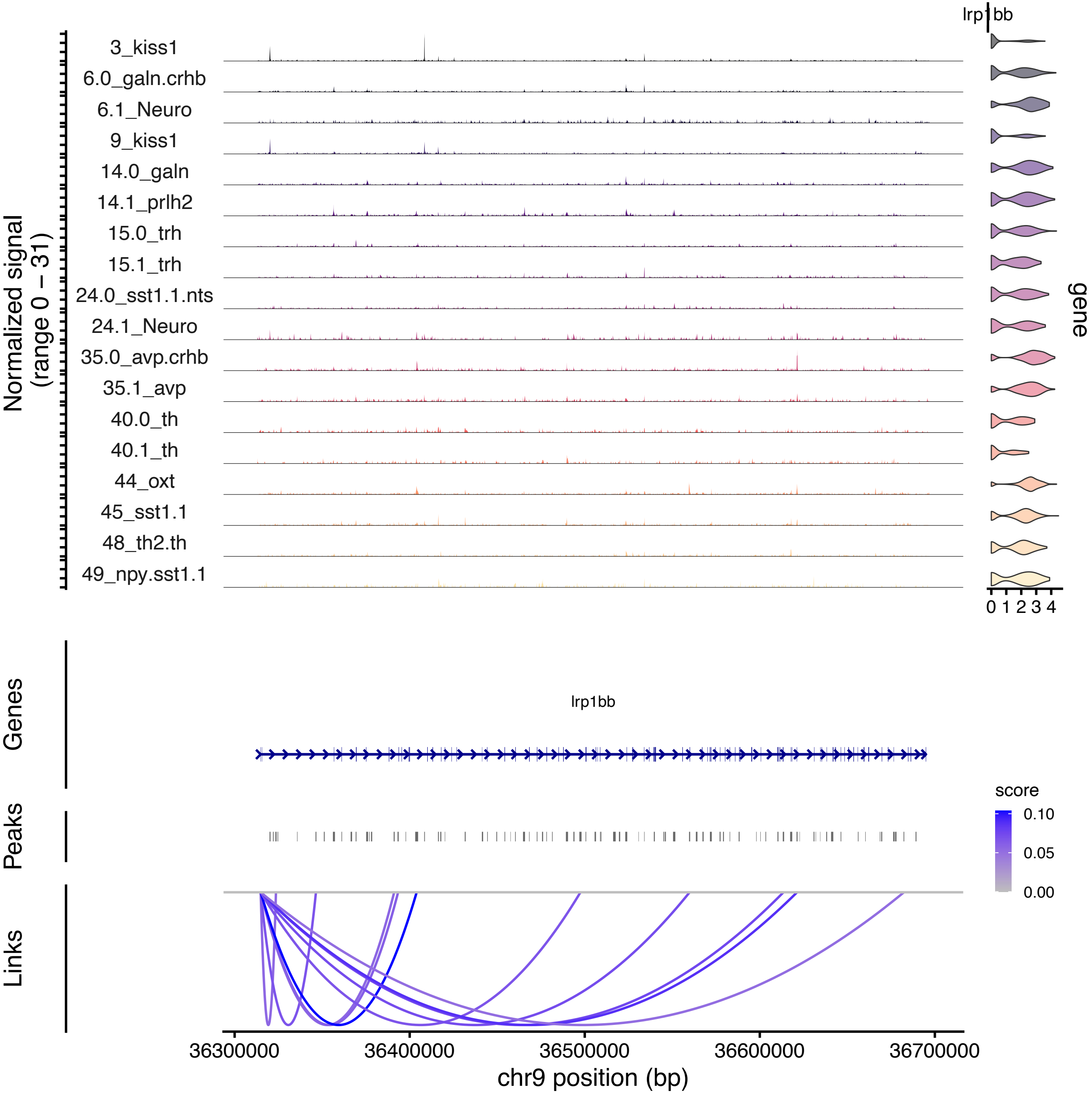

lrp1bb
Normalized signal
(range 0 – 31)
3_kiss1
6.0_galn.crhb
6.1_Neuro
9_kiss1
14.0_galn
14.1_prlh2
15.0_trh
15.1_trh
24.0_sst1.1.nts
24.1_Neuro
35.0_avp.crhb
35.1_avp
40.0_th
40.1_th
44_oxt
45_sst1.1
48_th2.th
49_npy.sst1.1
gene
0 1 2 3 4
Genes
lrp1bb
Peaks
score
0.10
0.05
0.00
Links
36300000
36400000
36500000
36600000
36700000
chr9 position (bp)

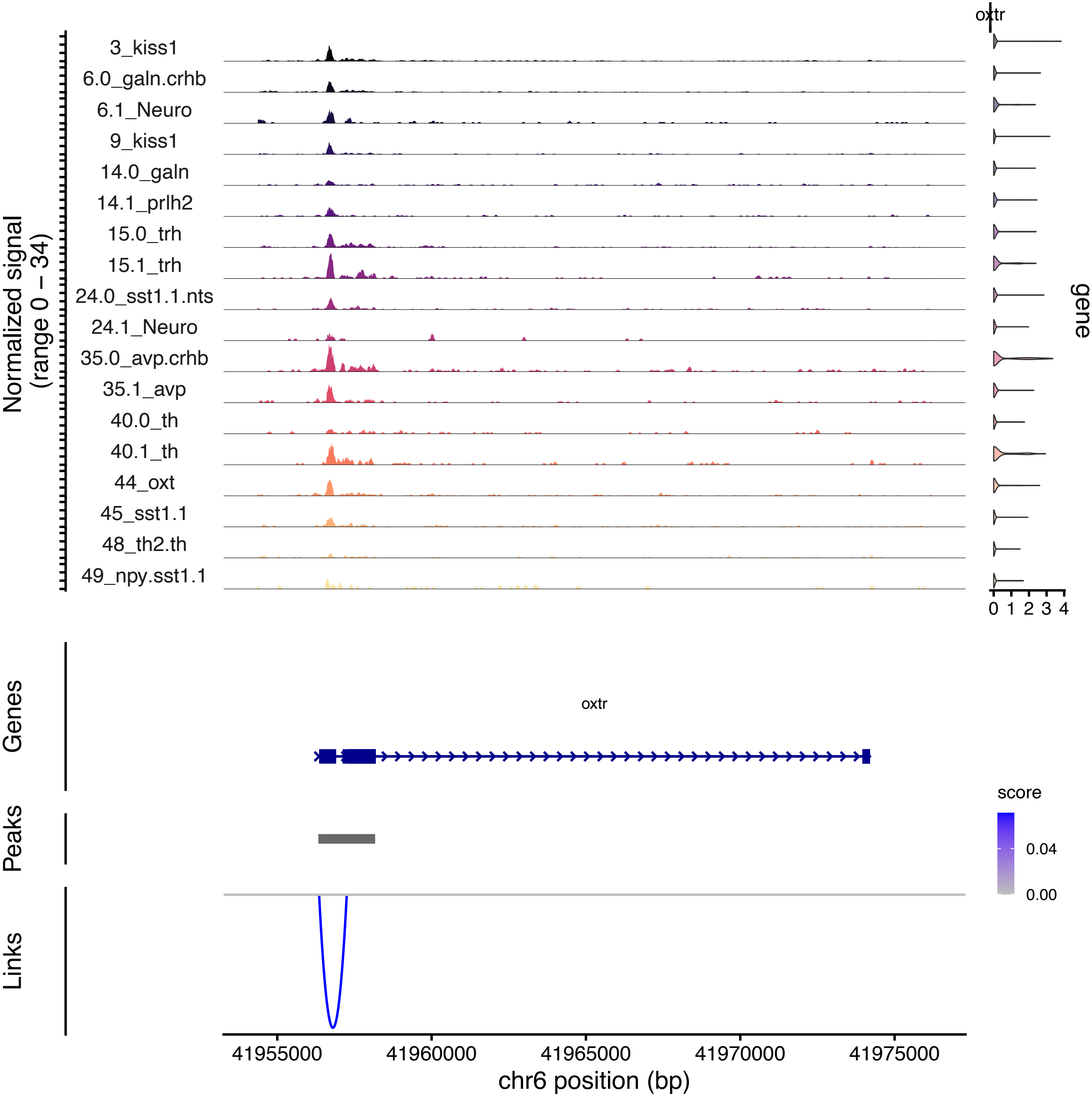

Normalized signal
(range 0 – 34)
3_kiss1
6.0_galn.crhb
6.1_Neuro
9_kiss1
14.0_galn
14.1_prlh2
15.0_trh
15.1_trh
24.0_sst1.1.nts
24.1_Neuro
35.0_avp.crhb
35.1_avp
40.0_th
40.1_th
44_oxt
45_sst1.1
48_th2.th
49_npy.sst1.1
oxtr
gene
0 1 2 3 4
Genes
oxtr
Peaks
Links
score
0.04
0.00
41955000 41960000 41965000 41970000 41975000
chr6 position (bp)

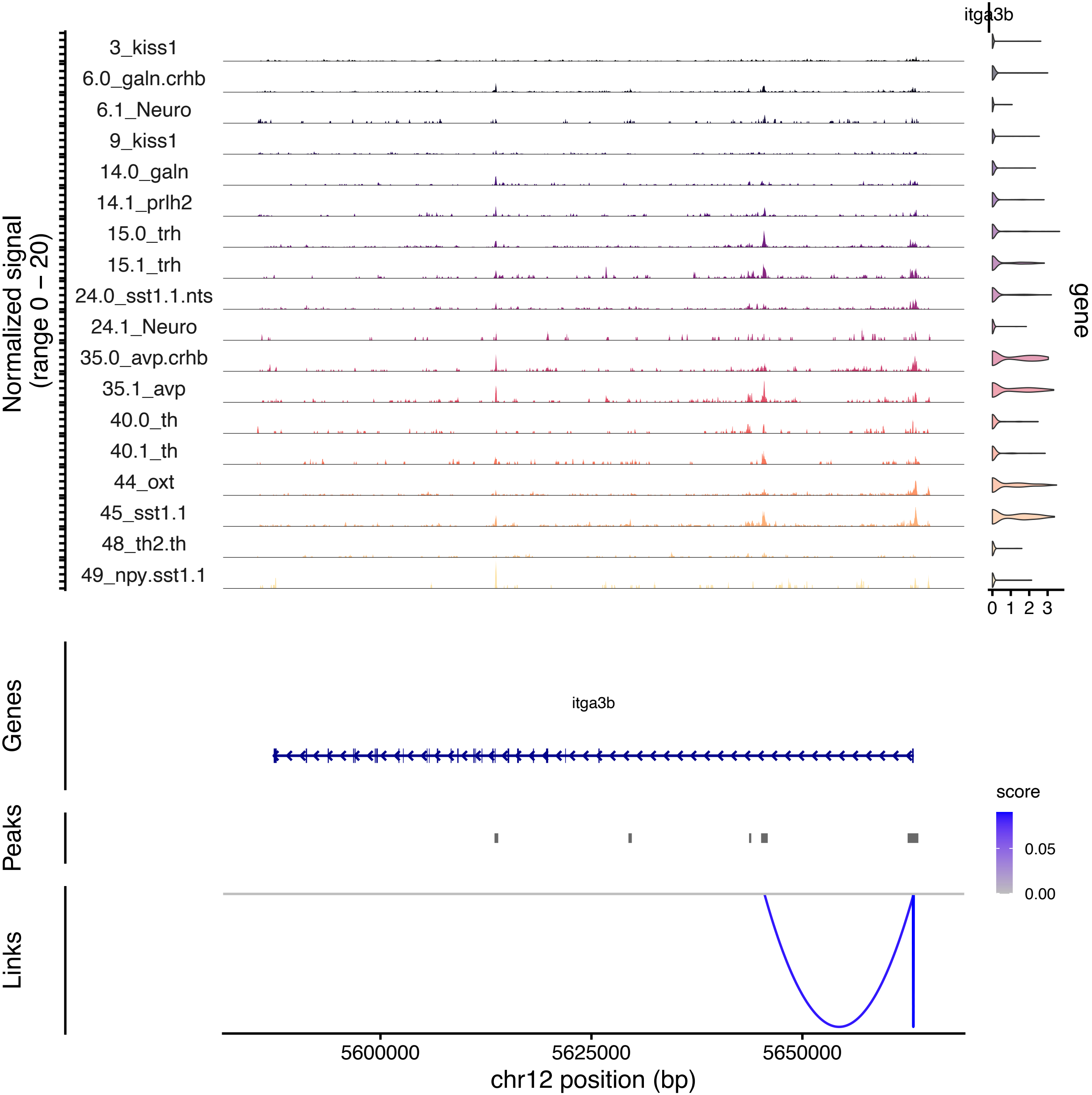

itga3b
Normalized signal
(range 0 – 20)
3_kiss1
6.0_galn.crhb
6.1_Neuro
9_kiss1
14.0_galn
14.1_prlh2
15.0_trh
15.1_trh
24.0_sst1.1.nts
24.1_Neuro
35.0_avp.crhb
35.1_avp
40.0_th
40.1_th
44_oxt
45_sst1.1
48_th2.th
49_npy.sst1.1
gene
0 1 2 3
Genes
itga3b
Peaks
score
0.05
0.00
Links
5600000
5625000
5650000
chr12 position (bp)

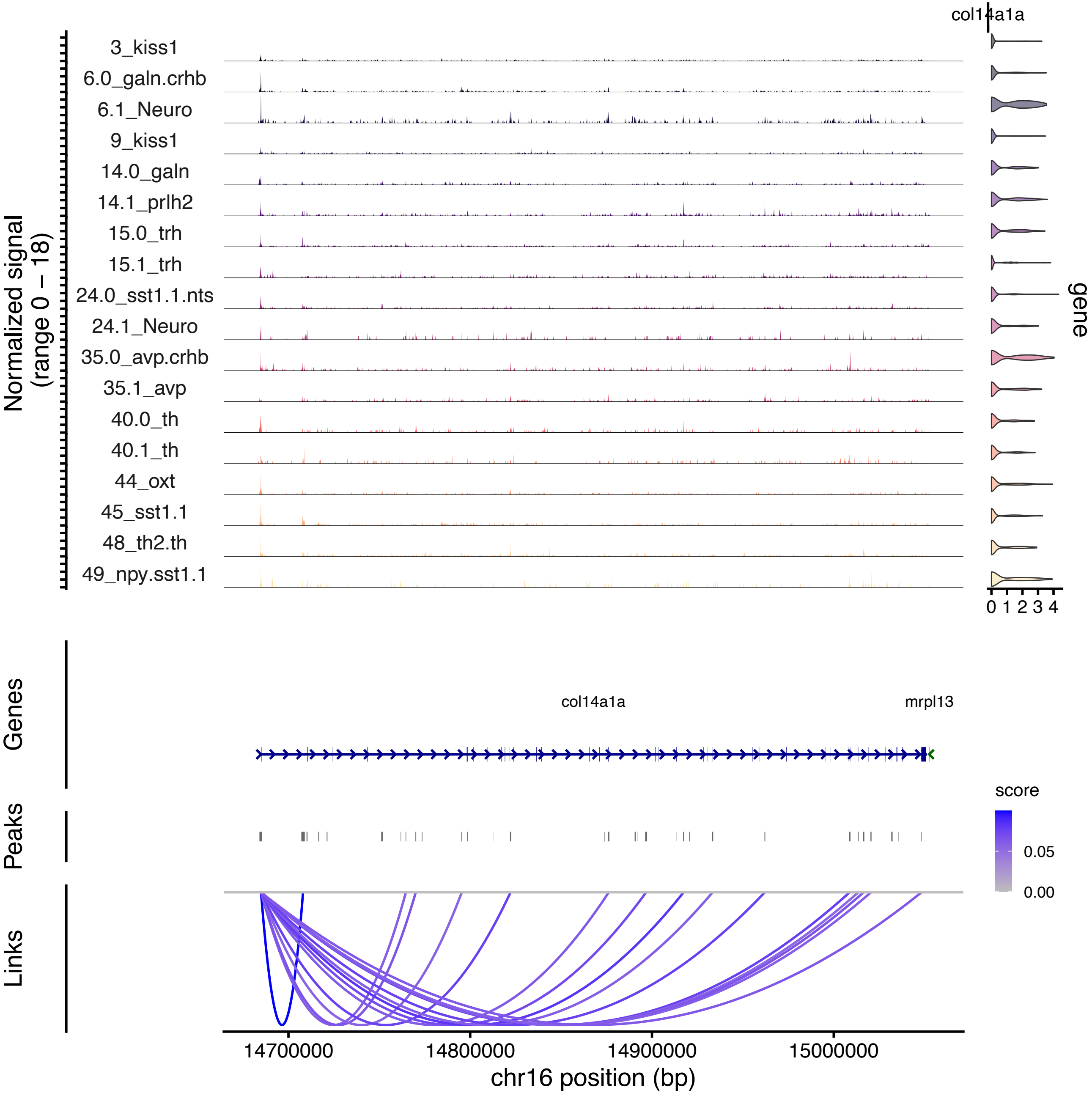

col14a1a
Normalized signal
(range 0 – 18)
3_kiss1
6.0_galn.crhb
6.1_Neuro
9_kiss1
14.0_galn
14.1_prlh2
15.0_trh
15.1_trh
24.0_sst1.1.nts
24.1_Neuro
35.0_avp.crhb
35.1_avp
40.0_th
40.1_th
44_oxt
45_sst1.1
48_th2.th
49_npy.sst1.1
gene
0 1 2 3 4
Genes
col14a1a
mrpl13
Peaks
score
0.05
0.00
Links
14700000
14800000
14900000
15000000
chr16 position (bp)

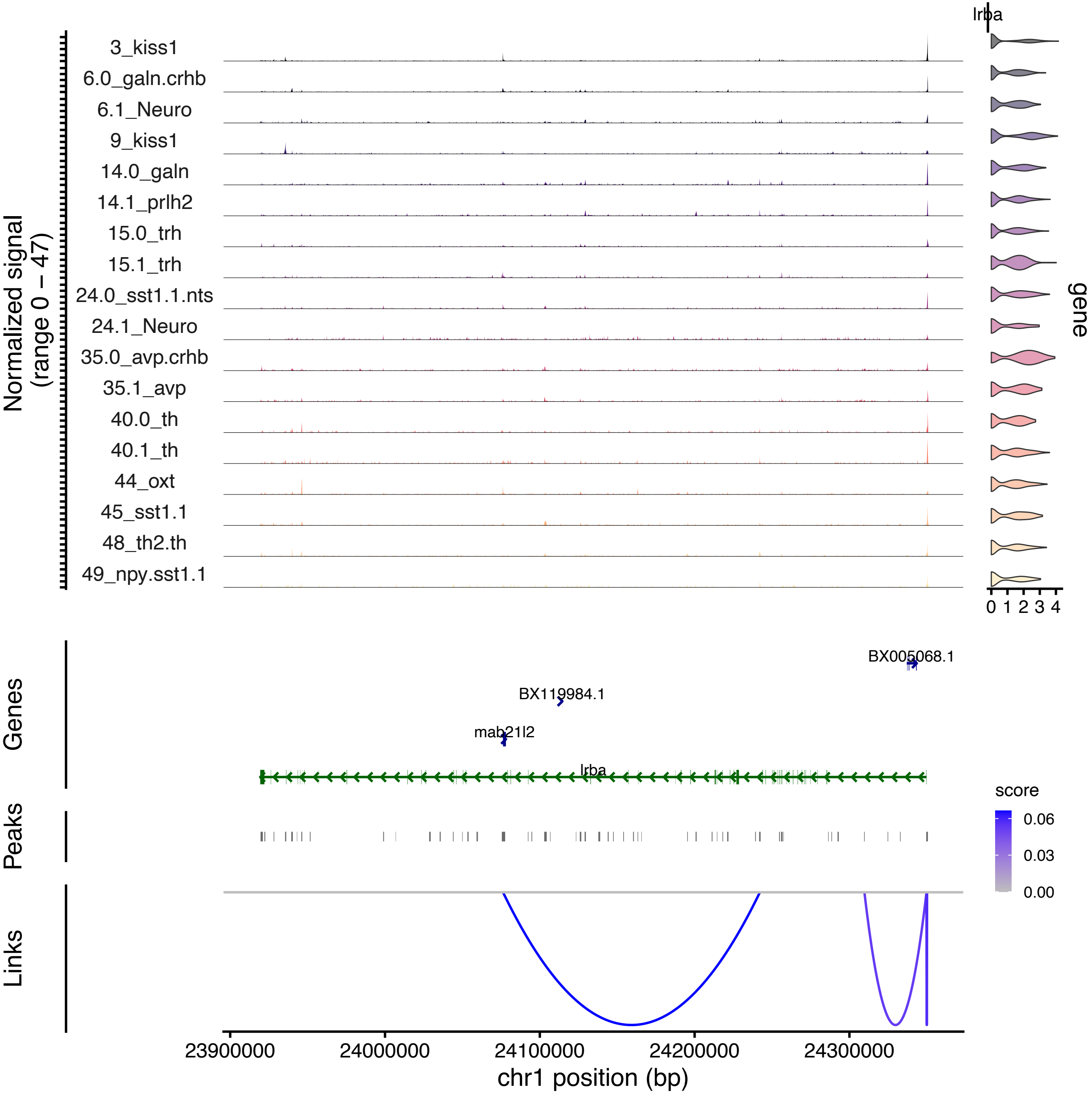

Normalized signal
(range 0 – 47)
3_kiss1
6.0_galn.crhb
6.1_Neuro
9_kiss1
14.0_galn
14.1_prlh2
15.0_trh
15.1_trh
24.0_sst1.1.nts
24.1_Neuro
35.0_avp.crhb
35.1_avp
40.0_th
40.1_th
44_oxt
45_sst1.1
48_th2.th
49_npy.sst1.1
lrba
gene
0 1 2 3 4
Genes
BX005068.1
BX119984.1
mab21l2
lrba
Peaks
score
0.06
0.03
0.00
Links
23900000 24000000 24100000 24200000 24300000
chr1 position (bp)

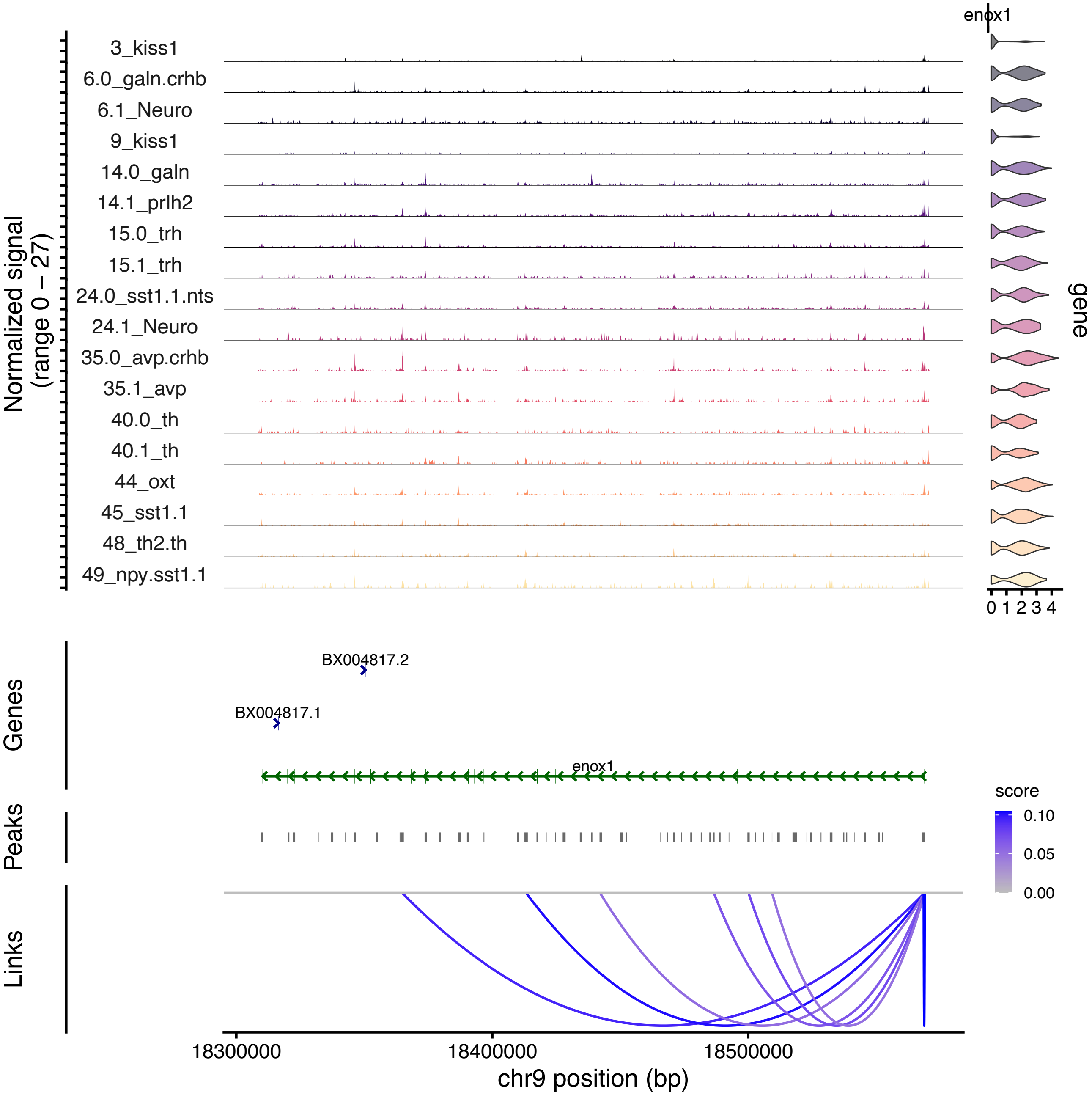

enox1
Normalized signal
(range 0 – 27)
3_kiss1
6.0_galn.crhb
6.1_Neuro
9_kiss1
14.0_galn
14.1_prlh2
15.0_trh
15.1_trh
24.0_sst1.1.nts
24.1_Neuro
35.0_avp.crhb
35.1_avp
40.0_th
40.1_th
44_oxt
45_sst1.1
48_th2.th
49_npy.sst1.1
gene
0 1 2 3 4
Genes
BX004817.2
BX004817.1
enox1
Peaks
score
0.10
0.05
0.00
Links
18300000
18400000
18500000
chr9 position (bp)

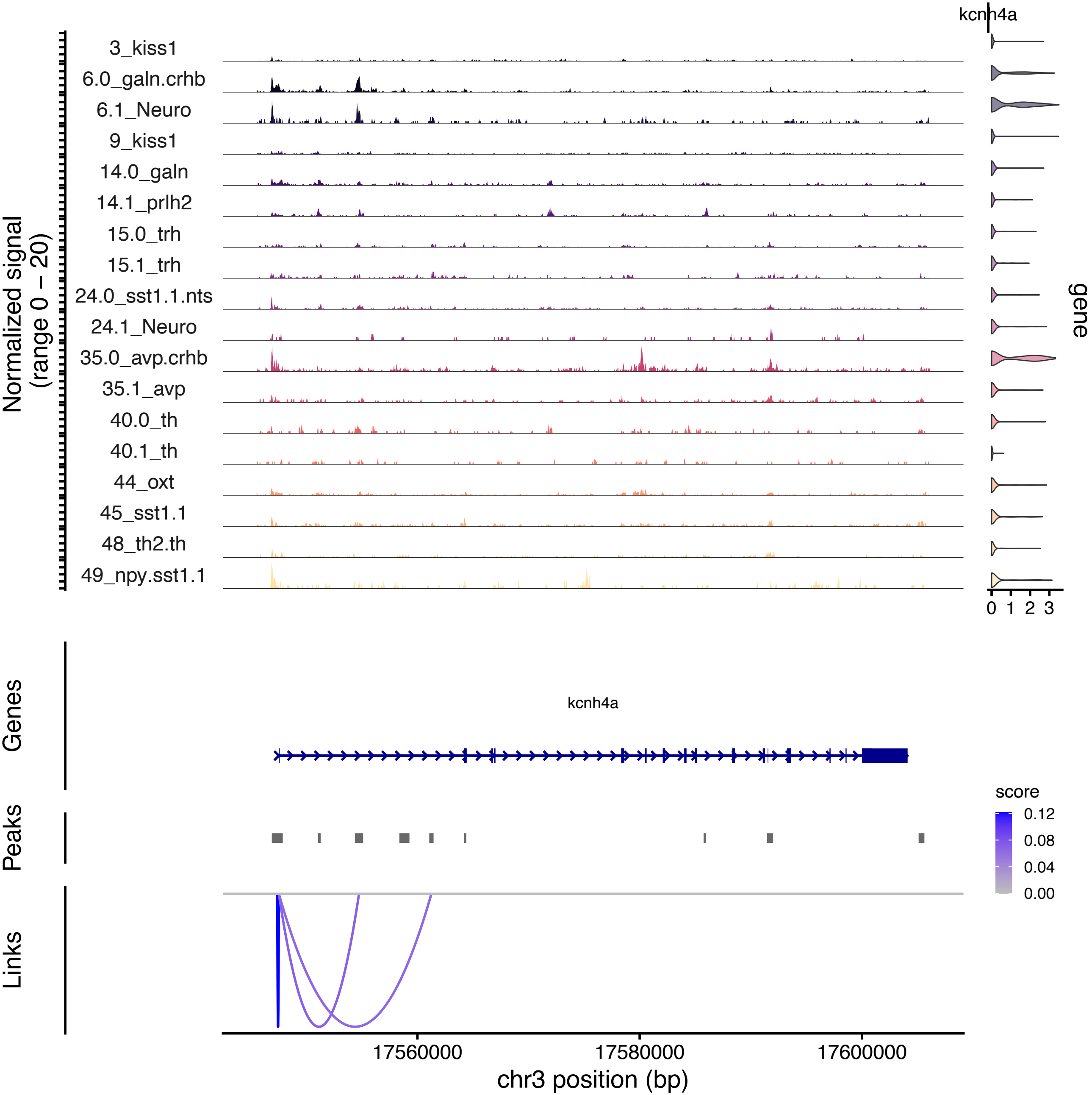

kcnh4a
Normalized signal
(range 0 – 20)
3_kiss1
6.0_galn.crhb
6.1_Neuro
9_kiss1
14.0_galn
14.1_prlh2
15.0_trh
15.1_trh
24.0_sst1.1.nts
24.1_Neuro
35.0_avp.crhb
35.1_avp
40.0_th
40.1_th
44_oxt
45_sst1.1
48_th2.th
49_npy.sst1.1
gene
0 1 2 3
Genes
kcnh4a
Peaks
score
0.12
0.08
0.04
0.00
Links
17560000
17580000
17600000
chr3 position (bp)

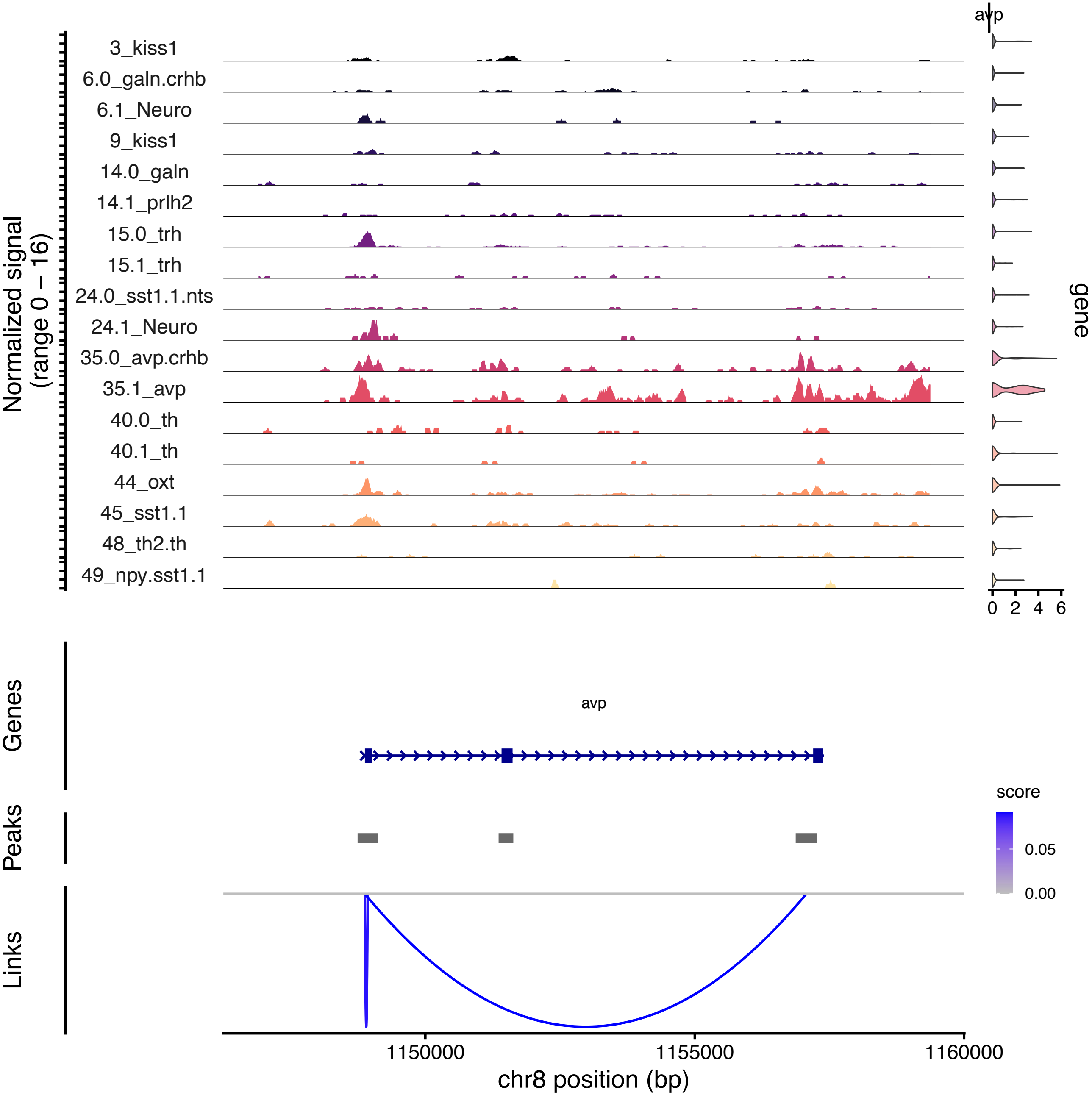

Normalized signal
(range 0 – 16)
3_kiss1
6.0_galn.crhb
6.1_Neuro
9_kiss1
14.0_galn
14.1_prlh2
15.0_trh
15.1_trh
24.0_sst1.1.nts
24.1_Neuro
35.0_avp.crhb
35.1_avp
40.0_th
40.1_th
44_oxt
45_sst1.1
48_th2.th
49_npy.sst1.1
avp
gene
0 2 4 6
Genes
avp
Peaks
score
0.05
0.00
Links
1150000
1155000
1160000
chr8 position (bp)

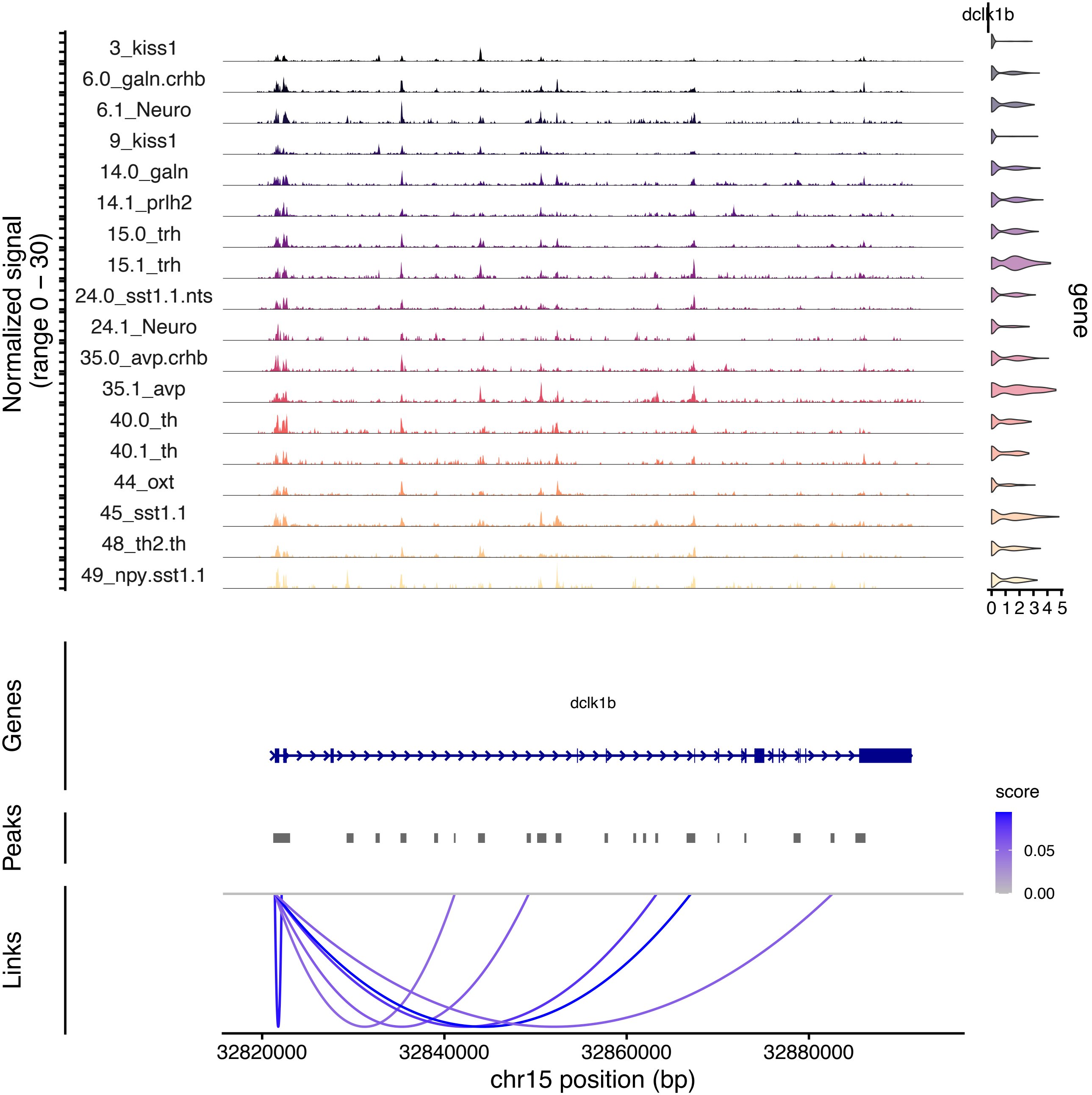

dclk1b
Normalized signal
(range 0 – 30)
3_kiss1
6.0_galn.crhb
6.1_Neuro
9_kiss1
14.0_galn
14.1_prlh2
15.0_trh
15.1_trh
24.0_sst1.1.nts
24.1_Neuro
35.0_avp.crhb
35.1_avp
40.0_th
40.1_th
44_oxt
45_sst1.1
48_th2.th
49_npy.sst1.1
gene
0 1 2 3 4 5
Genes
dclk1b
Peaks
Links
score
0.05
0.00
32820000
32840000
32860000
32880000
chr15 position (bp)

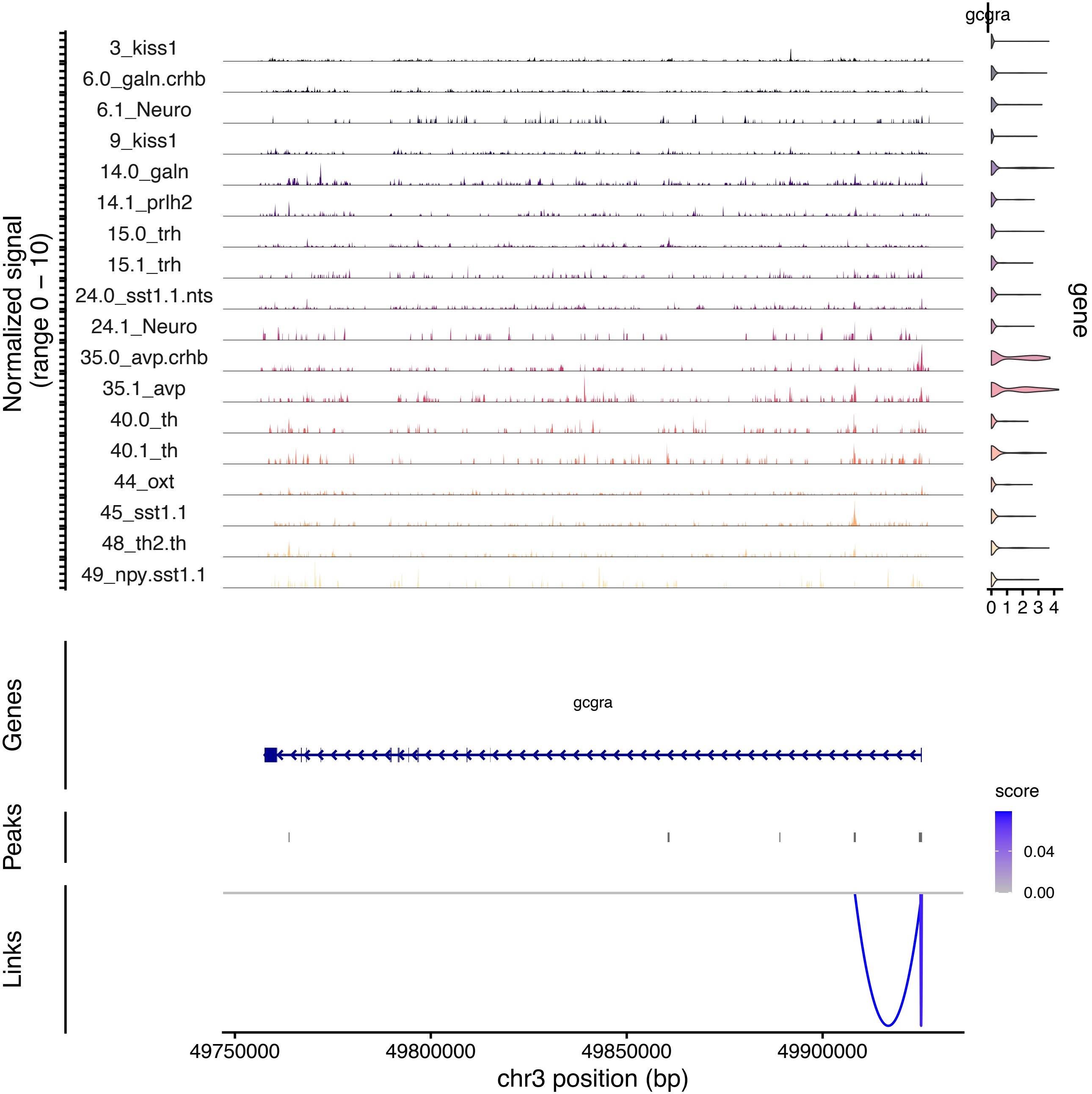

gcgra
Normalized signal
(range 0 – 10)
3_kiss1
6.0_galn.crhb
6.1_Neuro
9_kiss1
14.0_galn
14.1_prlh2
15.0_trh
15.1_trh
24.0_sst1.1.nts
24.1_Neuro
35.0_avp.crhb
35.1_avp
40.0_th
40.1_th
44_oxt
45_sst1.1
48_th2.th
49_npy.sst1.1
gene
0 1 2 3 4
Genes
gcgra
Peaks
score
0.04
0.00
Links
49750000
49800000
49850000
49900000
chr3 position (bp)

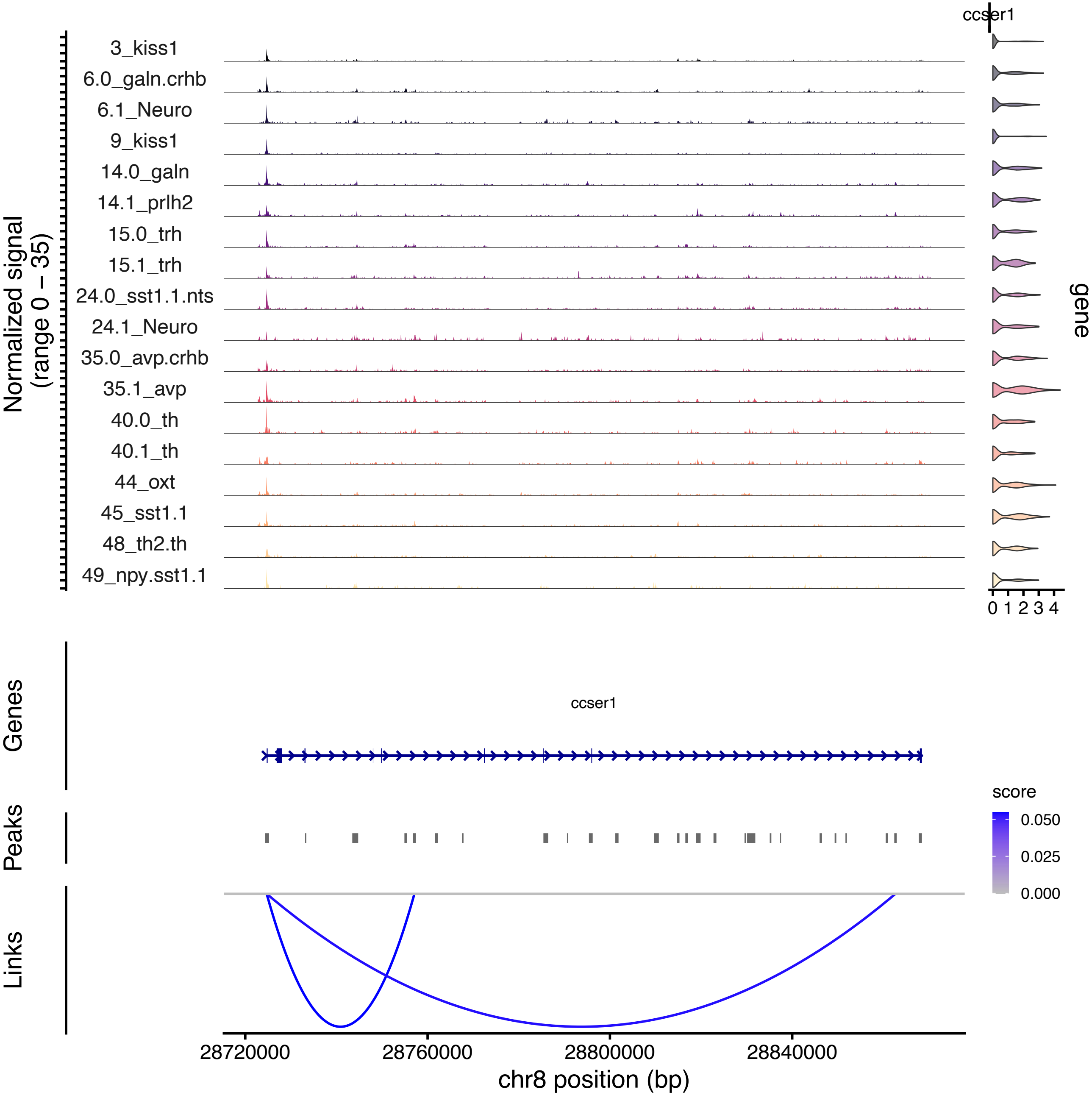

ccser1
Normalized signal
(range 0 – 35)
3_kiss1
6.0_galn.crhb
6.1_Neuro
9_kiss1
14.0_galn
14.1_prlh2
15.0_trh
15.1_trh
24.0_sst1.1.nts
24.1_Neuro
35.0_avp.crhb
35.1_avp
40.0_th
40.1_th
44_oxt
45_sst1.1
48_th2.th
49_npy.sst1.1
gene
0 1 2 3 4
Genes
ccser1
Peaks
score
0.050
0.025
0.000
Links
28720000
28760000
28800000
28840000
chr8 position (bp)

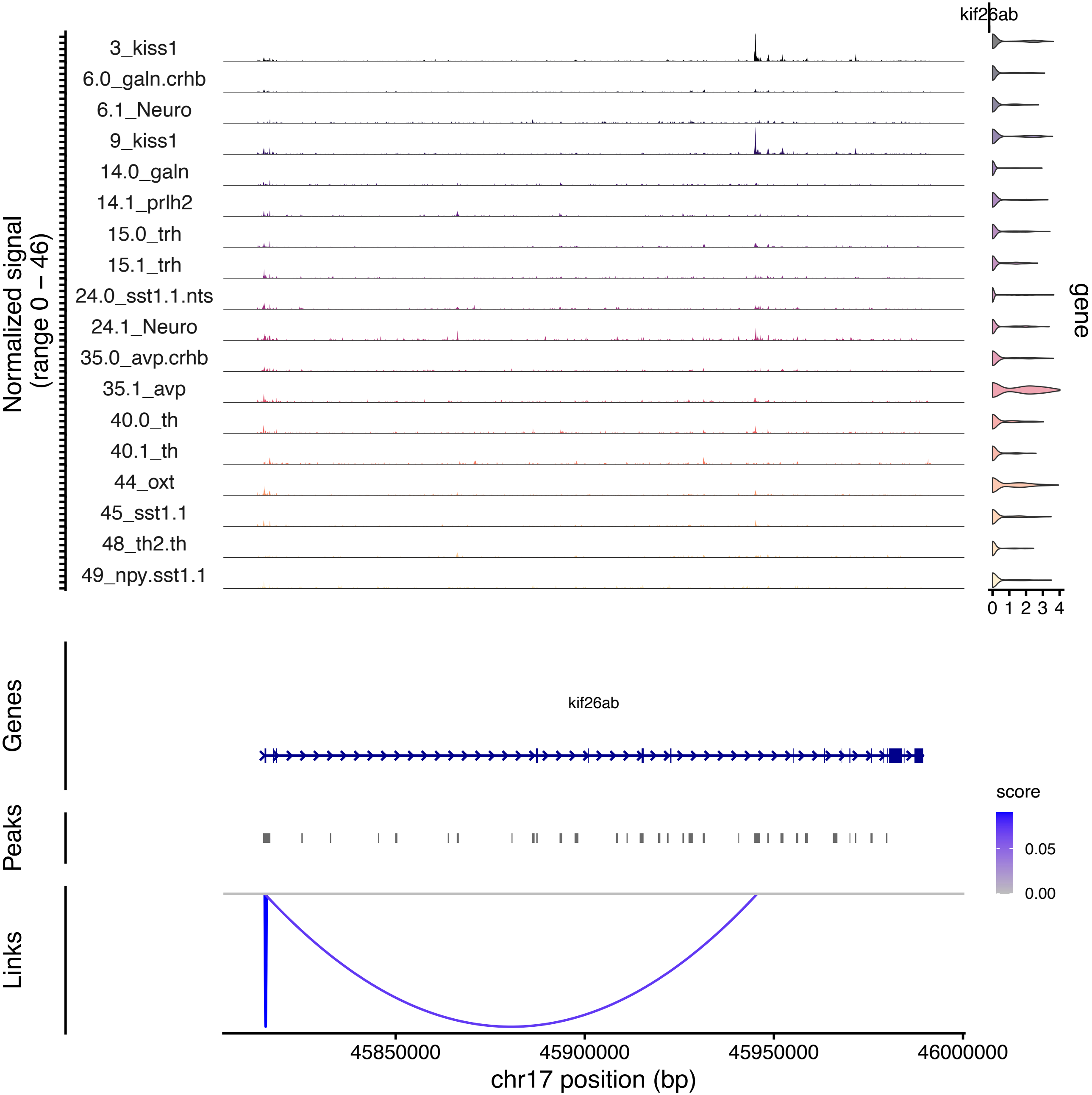

kif26ab
Normalized signal
(range 0 – 46)
3_kiss1
6.0_galn.crhb
6.1_Neuro
9_kiss1
14.0_galn
14.1_prlh2
15.0_trh
15.1_trh
24.0_sst1.1.nts
24.1_Neuro
35.0_avp.crhb
35.1_avp
40.0_th
40.1_th
44_oxt
45_sst1.1
48_th2.th
49_npy.sst1.1
gene
0 1 2 3 4
Genes
kif26ab
Peaks
score
0.05
0.00
Links
45850000
45900000
45950000
46000000
chr17 position (bp)

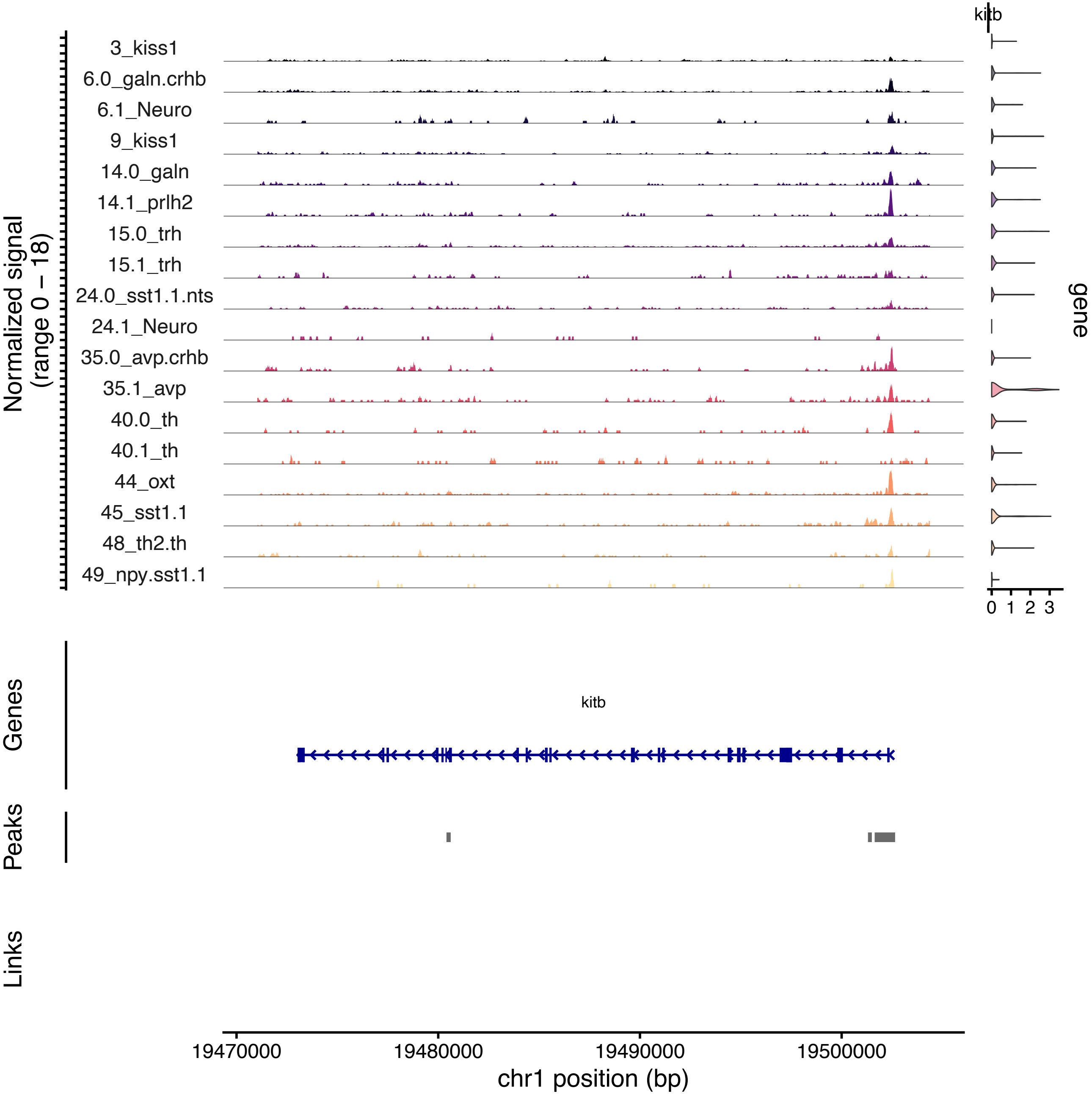

kitb
Normalized signal
(range 0 – 18)
3_kiss1
6.0_galn.crhb
6.1_Neuro
9_kiss1
14.0_galn
14.1_prlh2
15.0_trh
15.1_trh
24.0_sst1.1.nts
24.1_Neuro
35.0_avp.crhb
35.1_avp
40.0_th
40.1_th
44_oxt
45_sst1.1
48_th2.th
49_npy.sst1.1
gene
0 1 2 3
Genes
kitb
Peaks
Links
19470000 19480000 19490000 19500000
chr1 position (bp)

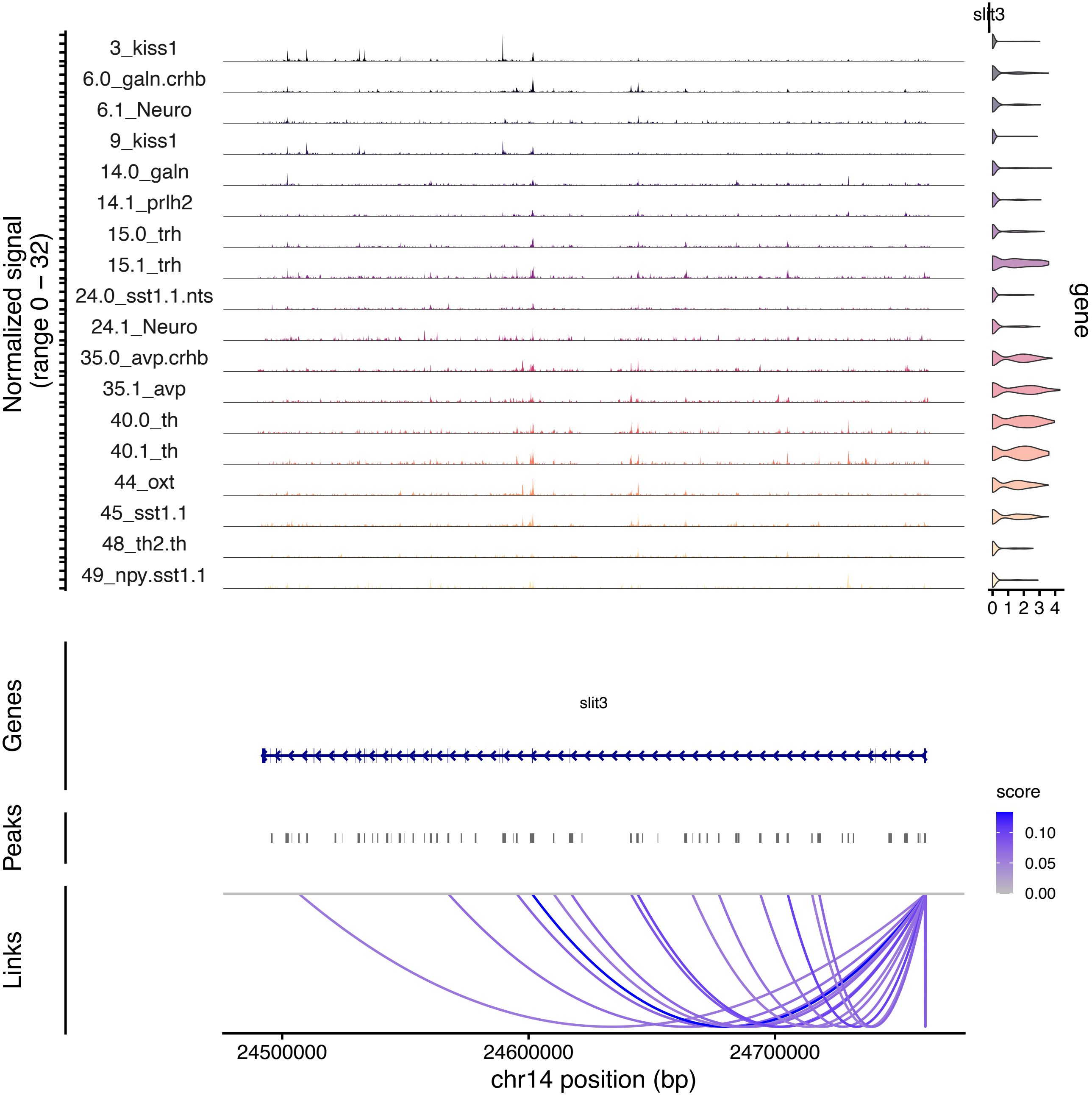

slit3
Normalized signal
(range 0 – 32)
3_kiss1
6.0_galn.crhb
6.1_Neuro
9_kiss1
14.0_galn
14.1_prlh2
15.0_trh
15.1_trh
24.0_sst1.1.nts
24.1_Neuro
35.0_avp.crhb
35.1_avp
40.0_th
40.1_th
44_oxt
45_sst1.1
48_th2.th
49_npy.sst1.1
gene
0 1 2 3 4
Genes
slit3
Peaks
score
0.10
0.05
0.00
Links
24500000
24600000
24700000
chr14 position (bp)

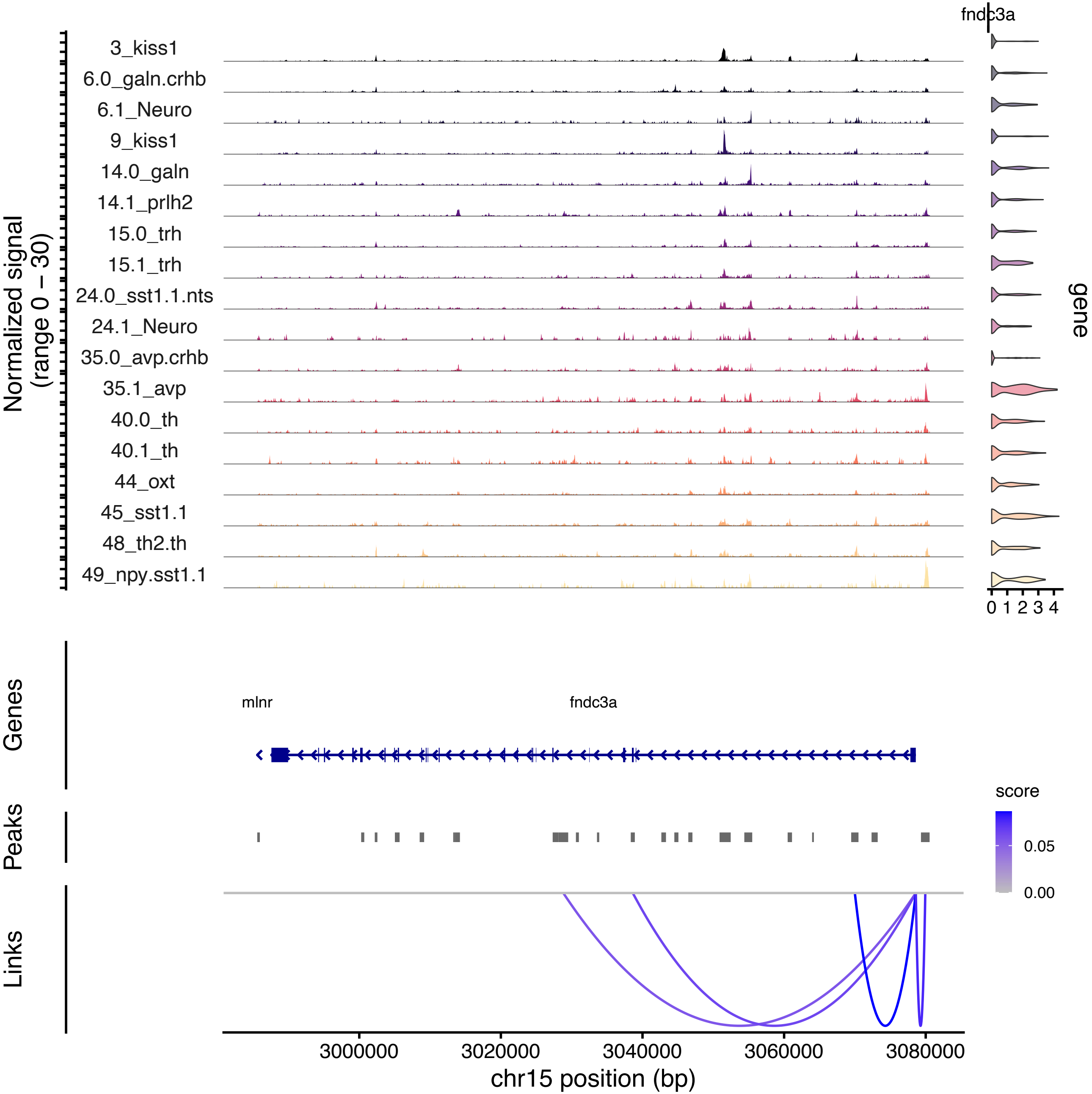

fndc3a
Normalized signal
(range 0 – 30)
3_kiss1
6.0_galn.crhb
6.1_Neuro
9_kiss1
14.0_galn
14.1_prlh2
15.0_trh
15.1_trh
24.0_sst1.1.nts
24.1_Neuro
35.0_avp.crhb
35.1_avp
40.0_th
40.1_th
44_oxt
45_sst1.1
48_th2.th
49_npy.sst1.1
gene
0 1 2 3 4
Genes
mlnr
fndc3a
Peaks
score
0.05
0.00
Links
3000000
3020000
3040000
3060000
3080000
chr15 position (bp)

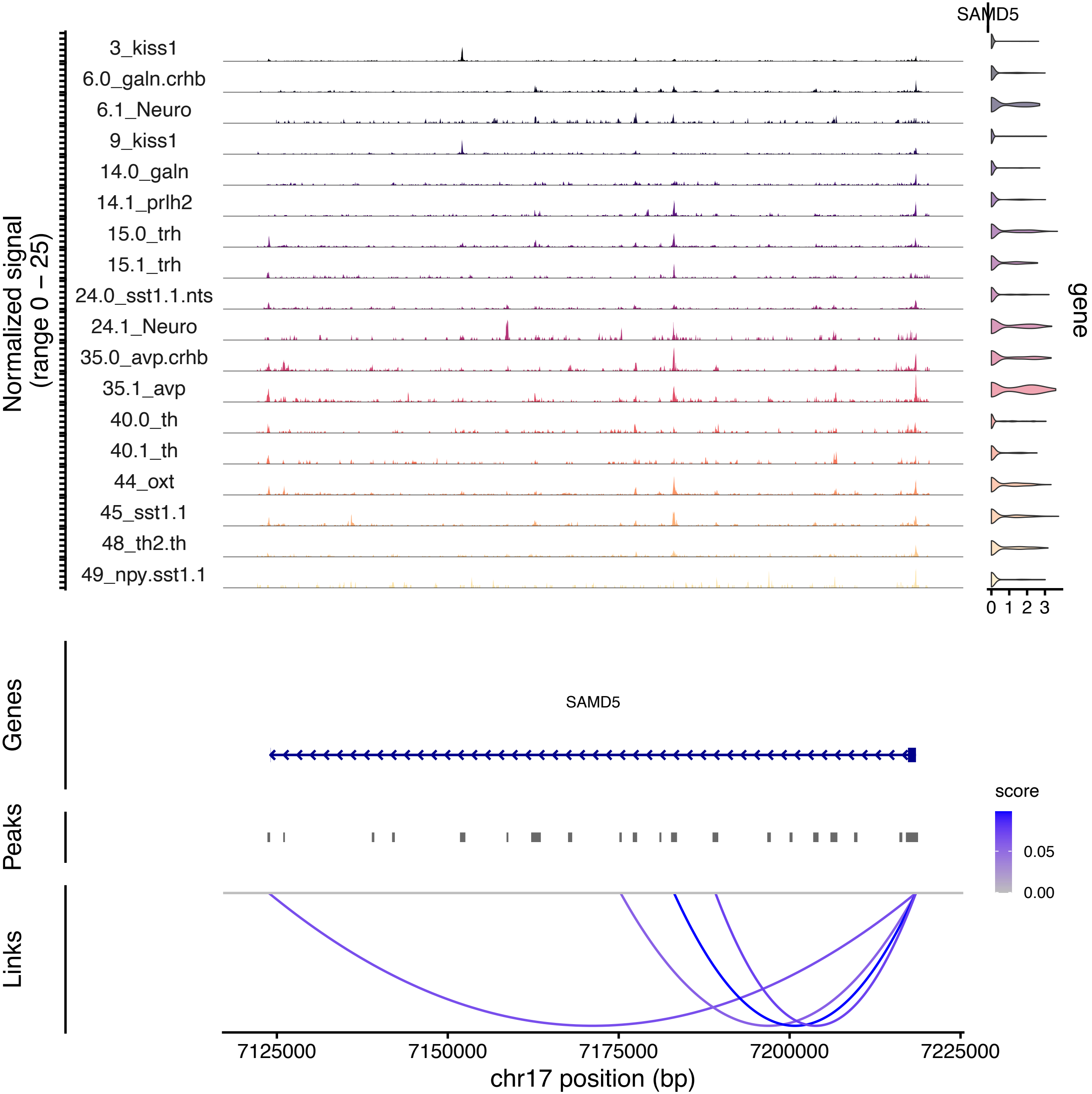

SAMD5
Normalized signal
(range 0 – 25)
3_kiss1
6.0_galn.crhb
6.1_Neuro
9_kiss1
14.0_galn
14.1_prlh2
15.0_trh
15.1_trh
24.0_sst1.1.nts
24.1_Neuro
35.0_avp.crhb
35.1_avp
40.0_th
40.1_th
44_oxt
45_sst1.1
48_th2.th
49_npy.sst1.1
gene
0 1 2 3
Genes
SAMD5
Peaks
score
0.05
0.00
Links
7125000 7150000 7175000 7200000 7225000
chr17 position (bp)

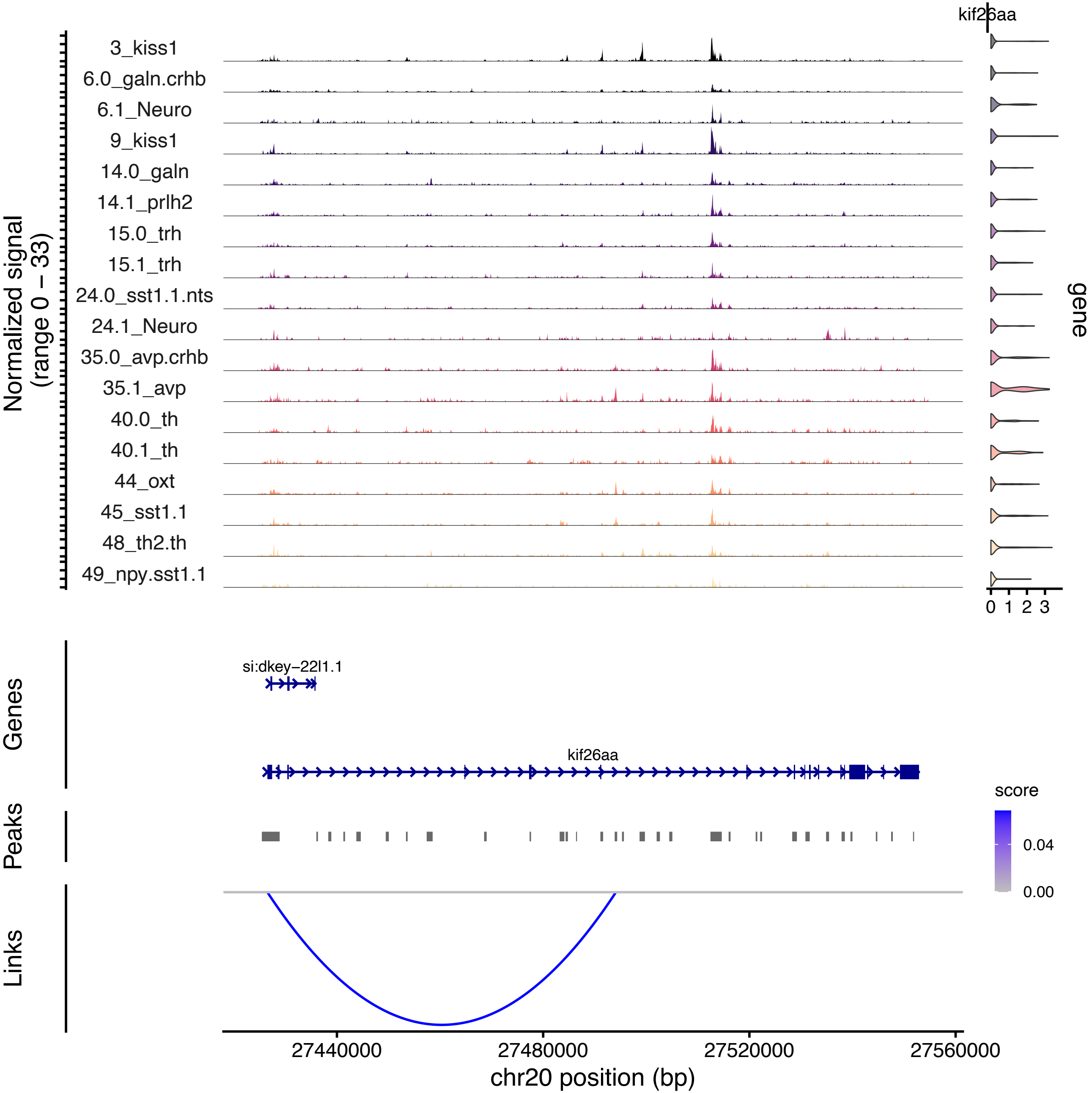

kif26aa
Normalized signal
(range 0 – 33)
3_kiss1
6.0_galn.crhb
6.1_Neuro
9_kiss1
14.0_galn
14.1_prlh2
15.0_trh
15.1_trh
24.0_sst1.1.nts
24.1_Neuro
35.0_avp.crhb
35.1_avp
40.0_th
40.1_th
44_oxt
45_sst1.1
48_th2.th
49_npy.sst1.1
gene
0 1 2 3
Genes
si:dkey–22l1.1
kif26aa
Peaks
Links
score
0.04
0.00
27440000 27480000 27520000 27560000
chr20 position (bp)

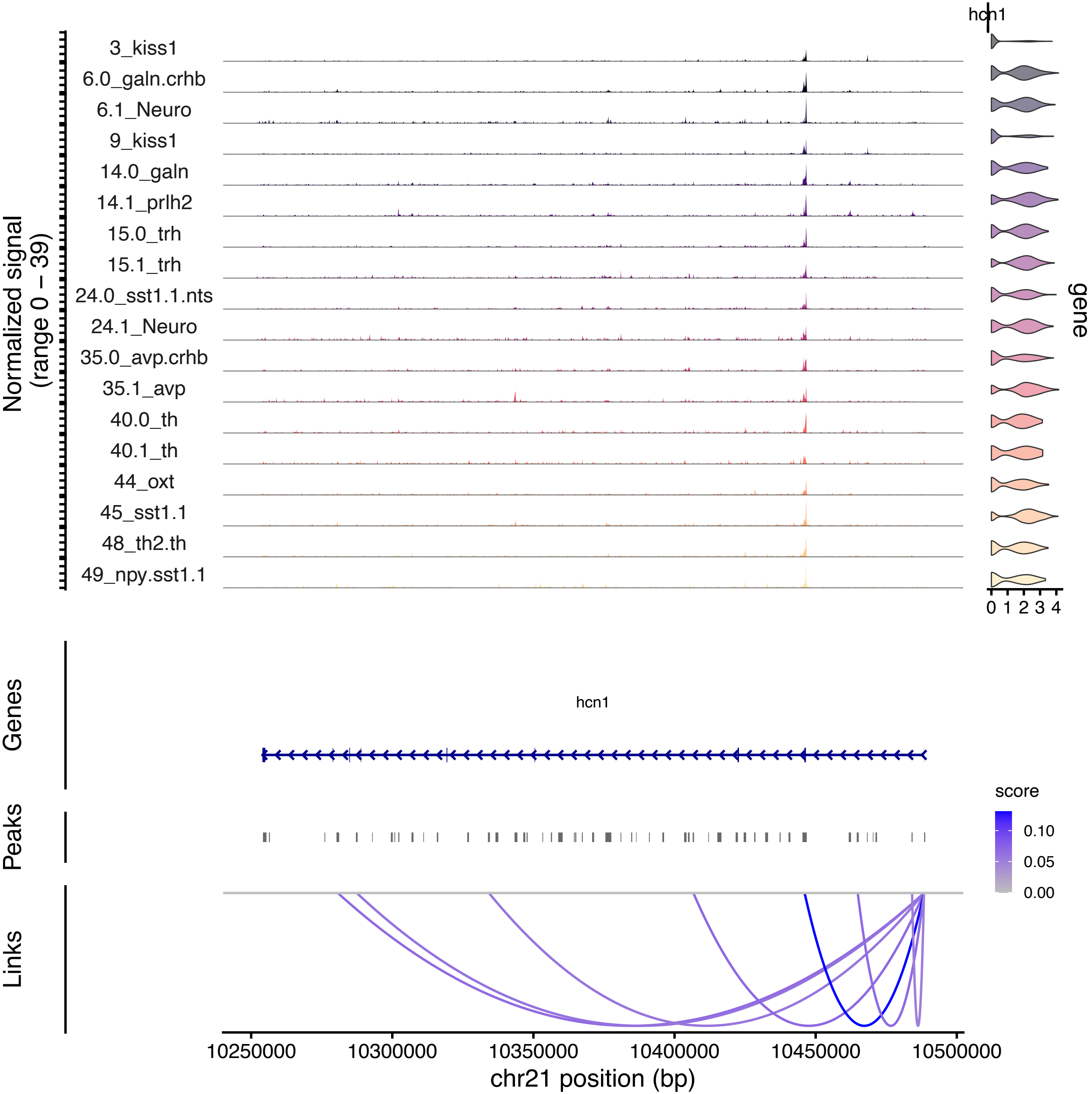

hcn1
Normalized signal
(range 0 – 39)
3_kiss1
6.0_galn.crhb
6.1_Neuro
9_kiss1
14.0_galn
14.1_prlh2
15.0_trh
15.1_trh
24.0_sst1.1.nts
24.1_Neuro
35.0_avp.crhb
35.1_avp
40.0_th
40.1_th
44_oxt
45_sst1.1
48_th2.th
49_npy.sst1.1
gene
0 1 2 3 4
Genes
hcn1
Peaks
score
0.10
0.05
0.00
Links
10250000
10300000
10350000
10400000
10450000
10500000
chr21 position (bp)

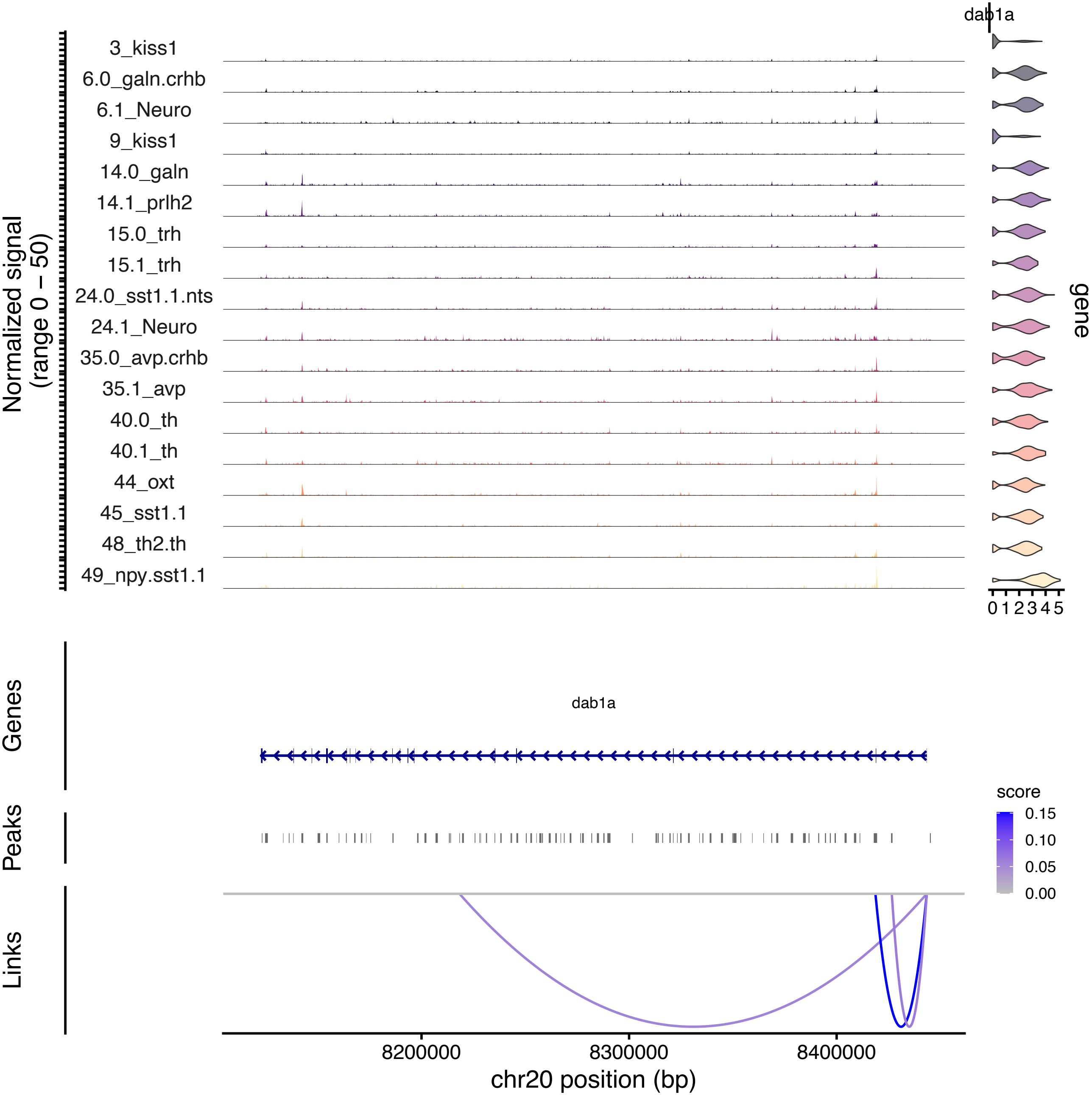

dab1a
Normalized signal
(range 0 – 50)
3_kiss1
6.0_galn.crhb
6.1_Neuro
9_kiss1
14.0_galn
14.1_prlh2
15.0_trh
15.1_trh
24.0_sst1.1.nts
24.1_Neuro
35.0_avp.crhb
35.1_avp
40.0_th
40.1_th
44_oxt
45_sst1.1
48_th2.th
49_npy.sst1.1
gene
0 1 2 3 4 5
Genes
dab1a
Peaks
score
0.15
0.10
0.05
0.00
Links
8200000
8300000
8400000
chr20 position (bp)

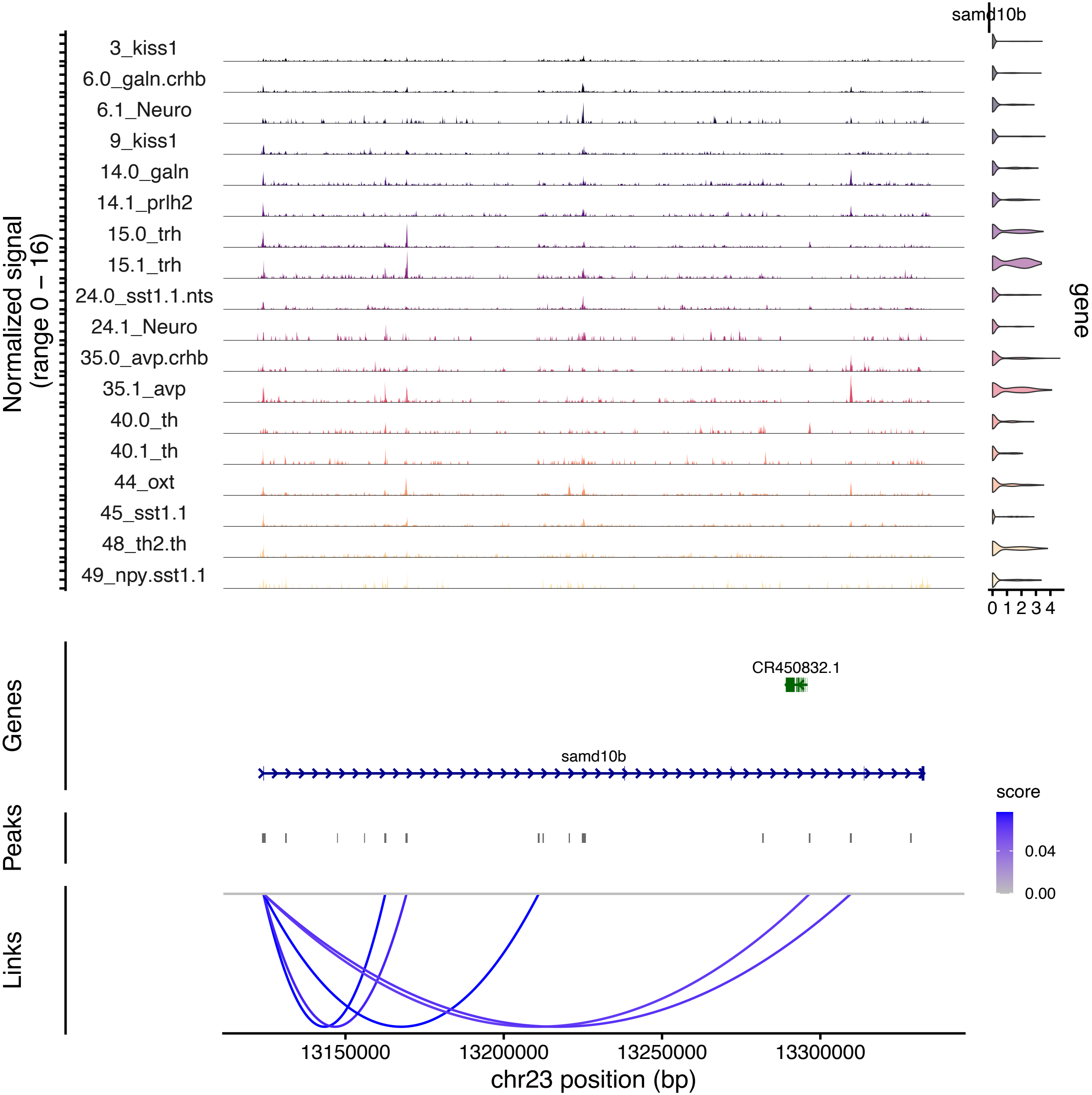

samd10b
Normalized signal
(range 0 – 16)
3_kiss1
6.0_galn.crhb
6.1_Neuro
9_kiss1
14.0_galn
14.1_prlh2
15.0_trh
15.1_trh
24.0_sst1.1.nts
24.1_Neuro
35.0_avp.crhb
35.1_avp
40.0_th
40.1_th
44_oxt
45_sst1.1
48_th2.th
49_npy.sst1.1
gene
0 1 2 3 4
Genes
CR450832.1
samd10b
Peaks
score
0.04
0.00
Links
13150000
13200000
13250000
13300000
chr23 position (bp)

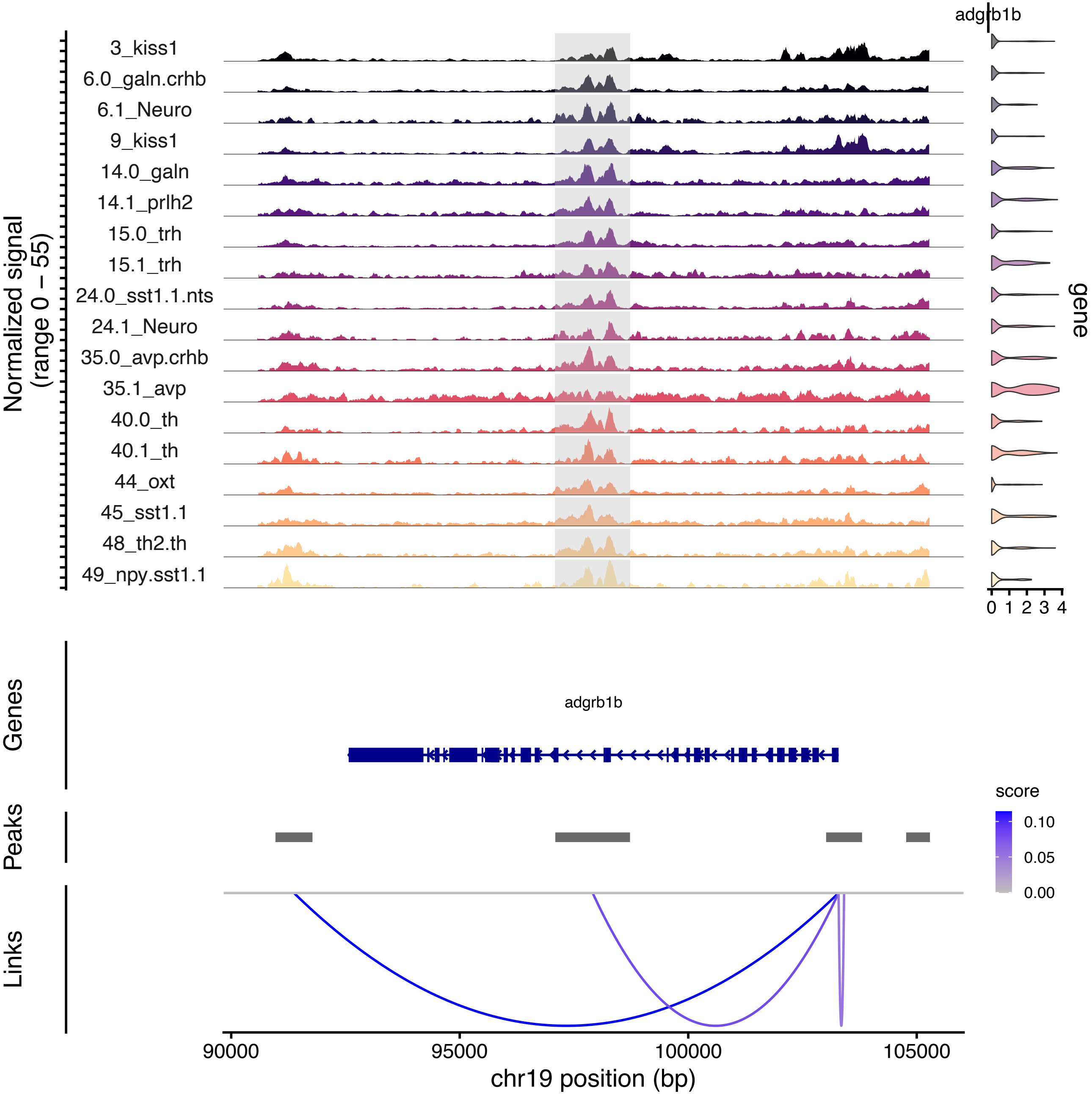

adgrb1b
Normalized signal
(range 0 – 55)
3_kiss1
6.0_galn.crhb
6.1_Neuro
9_kiss1
14.0_galn
14.1_prlh2
15.0_trh
15.1_trh
24.0_sst1.1.nts
24.1_Neuro
35.0_avp.crhb
35.1_avp
40.0_th
40.1_th
44_oxt
45_sst1.1
48_th2.th
49_npy.sst1.1
gene
0 1 2 3 4
Genes
adgrb1b
Peaks
score
0.10
0.05
0.00
Links
90000 95000 100000 105000
chr19 position (bp)

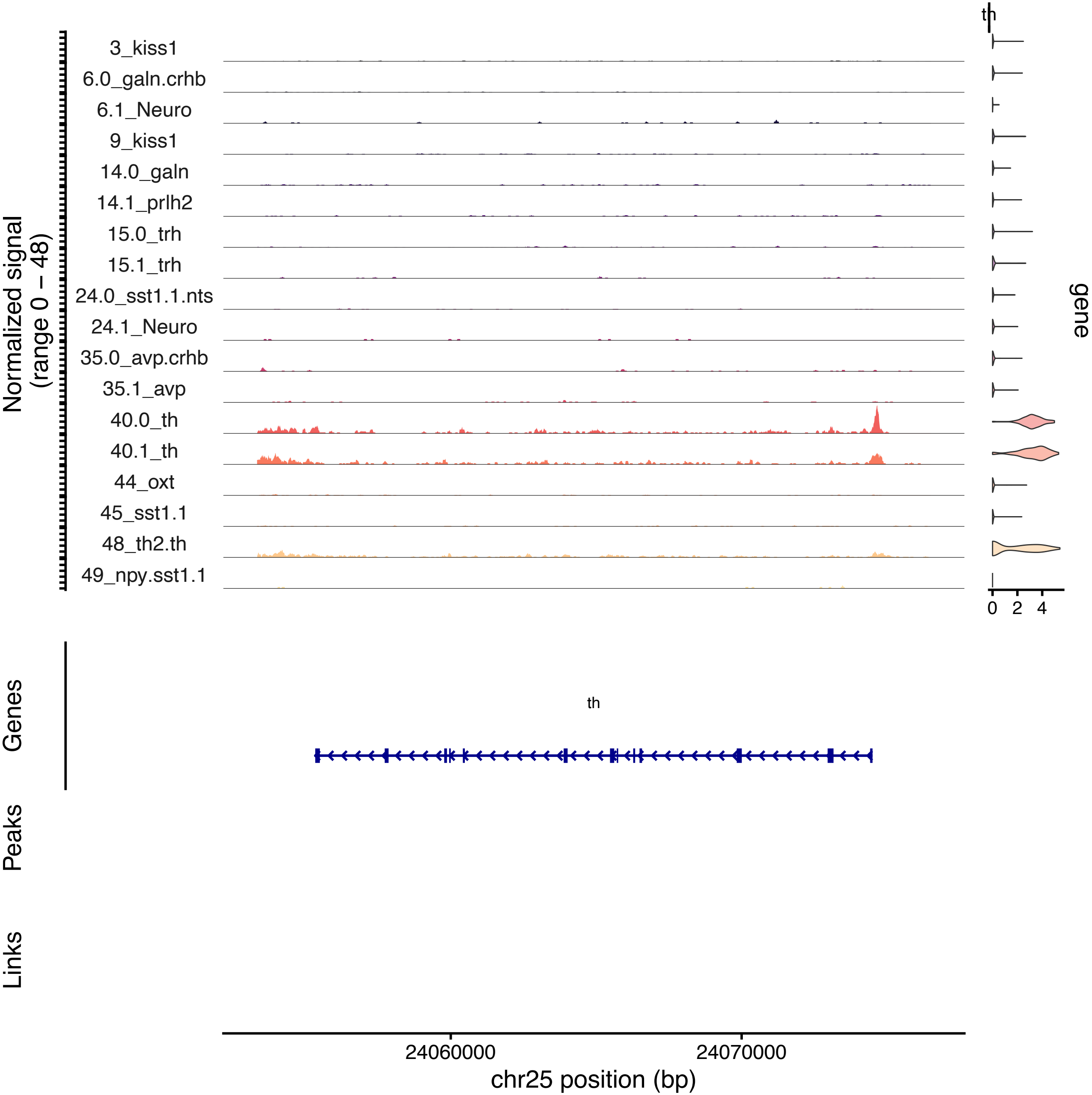

Normalized signal
(range 0 – 48)
3_kiss1
6.0_galn.crhb
6.1_Neuro
9_kiss1
14.0_galn
14.1_prlh2
15.0_trh
15.1_trh
24.0_sst1.1.nts
24.1_Neuro
35.0_avp.crhb
35.1_avp
40.0_th
40.1_th
44_oxt
45_sst1.1
48_th2.th
49_npy.sst1.1
th
gene
0 2 4
Genes
th
Peaks
Links
24060000
24070000
chr25 position (bp)

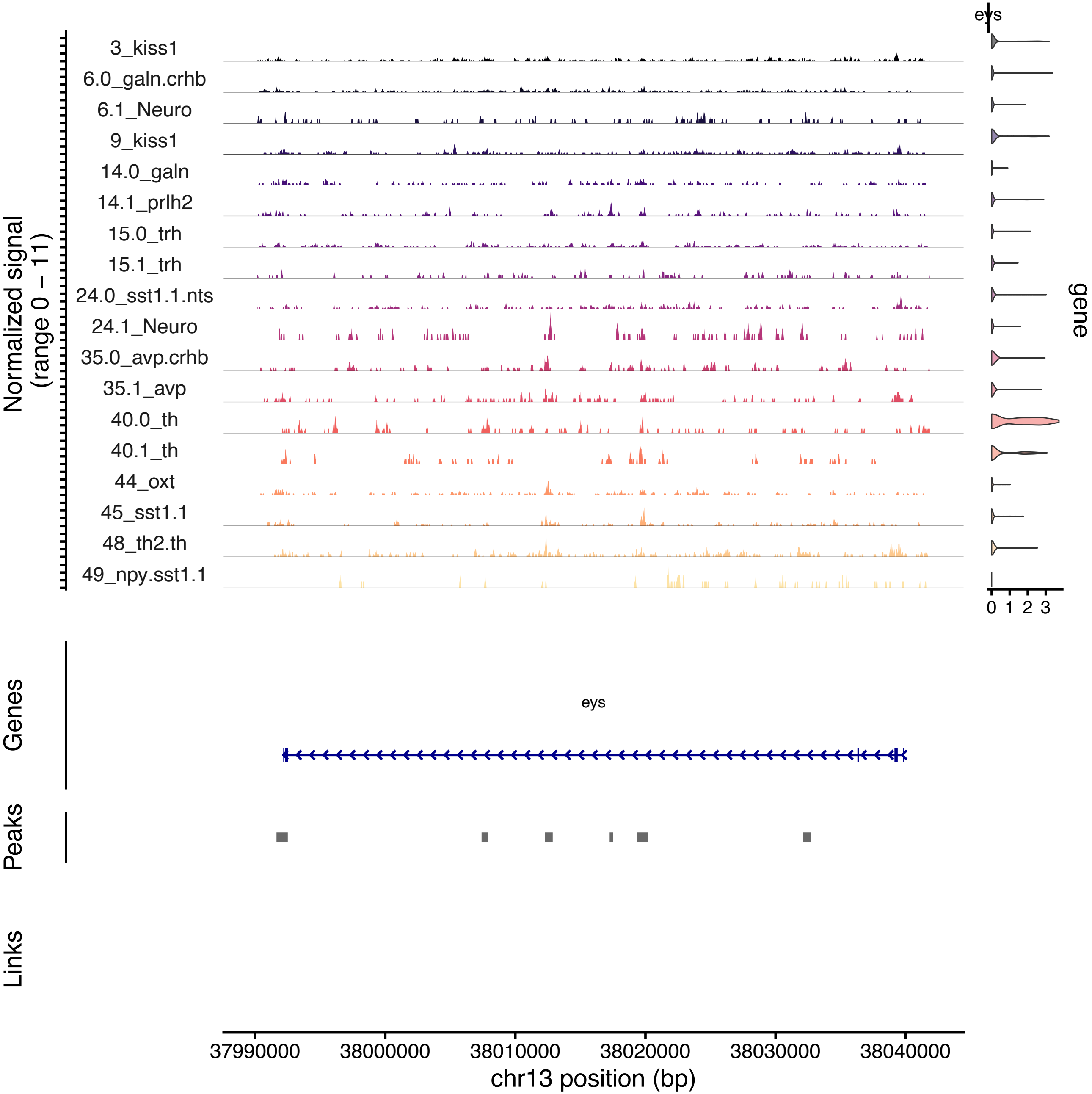

Normalized signal
(range 0 – 11)
3_kiss1
6.0_galn.crhb
6.1_Neuro
9_kiss1
14.0_galn
14.1_prlh2
15.0_trh
15.1_trh
24.0_sst1.1.nts
24.1_Neuro
35.0_avp.crhb
35.1_avp
40.0_th
40.1_th
44_oxt
45_sst1.1
48_th2.th
49_npy.sst1.1
eys
gene
0 1 2 3
Genes
eys
Peaks
Links
37990000 38000000 38010000 38020000 38030000 38040000
chr13 position (bp)

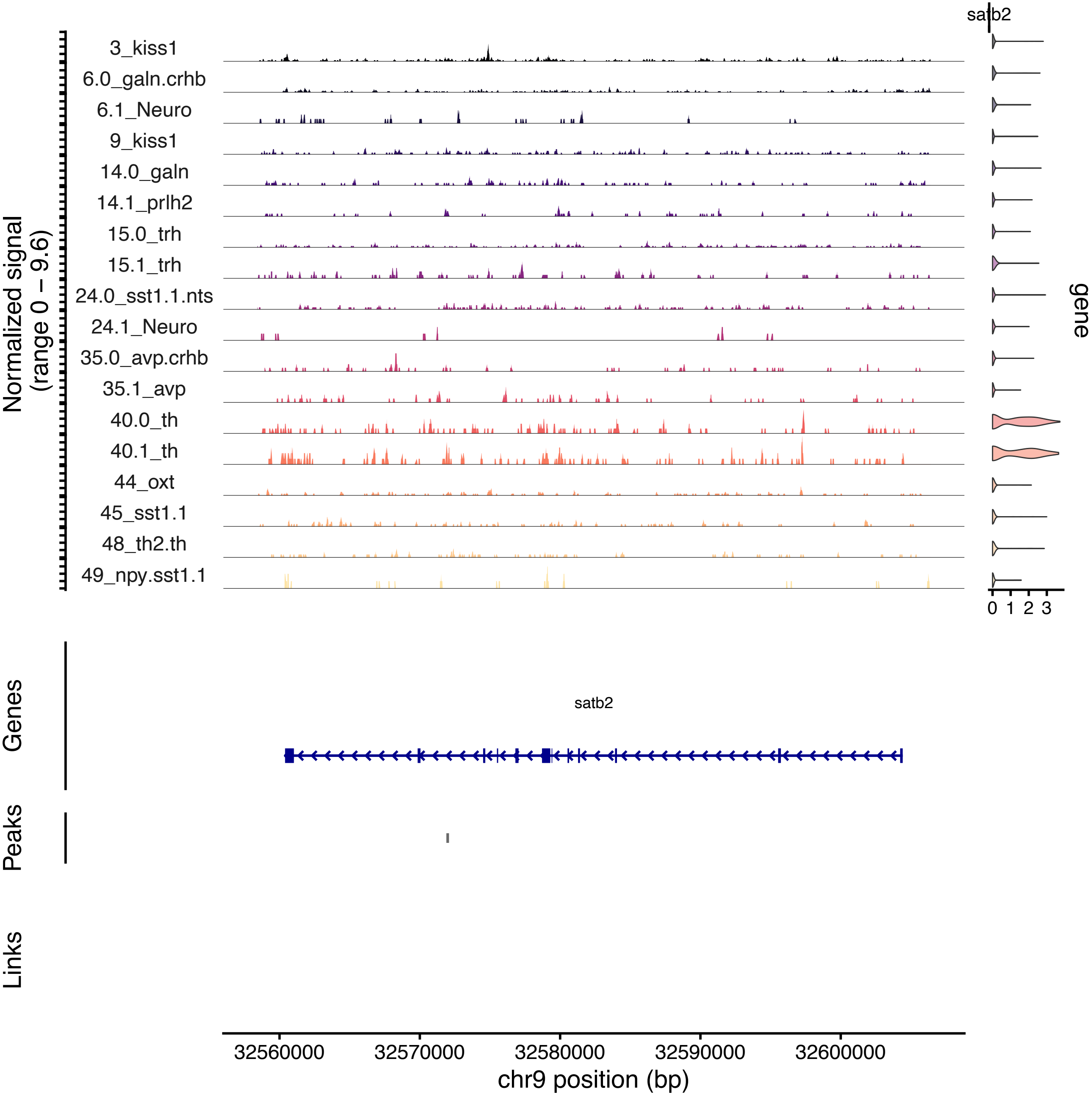

satb2
Normalized signal
(range 0 – 9.6)
3_kiss1
6.0_galn.crhb
6.1_Neuro
9_kiss1
14.0_galn
14.1_prlh2
15.0_trh
15.1_trh
24.0_sst1.1.nts
24.1_Neuro
35.0_avp.crhb
35.1_avp
40.0_th
40.1_th
44_oxt
45_sst1.1
48_th2.th
49_npy.sst1.1
gene
0 1 2 3
Genes
satb2
Peaks
Links
32560000 32570000 32580000 32590000 32600000
chr9 position (bp)

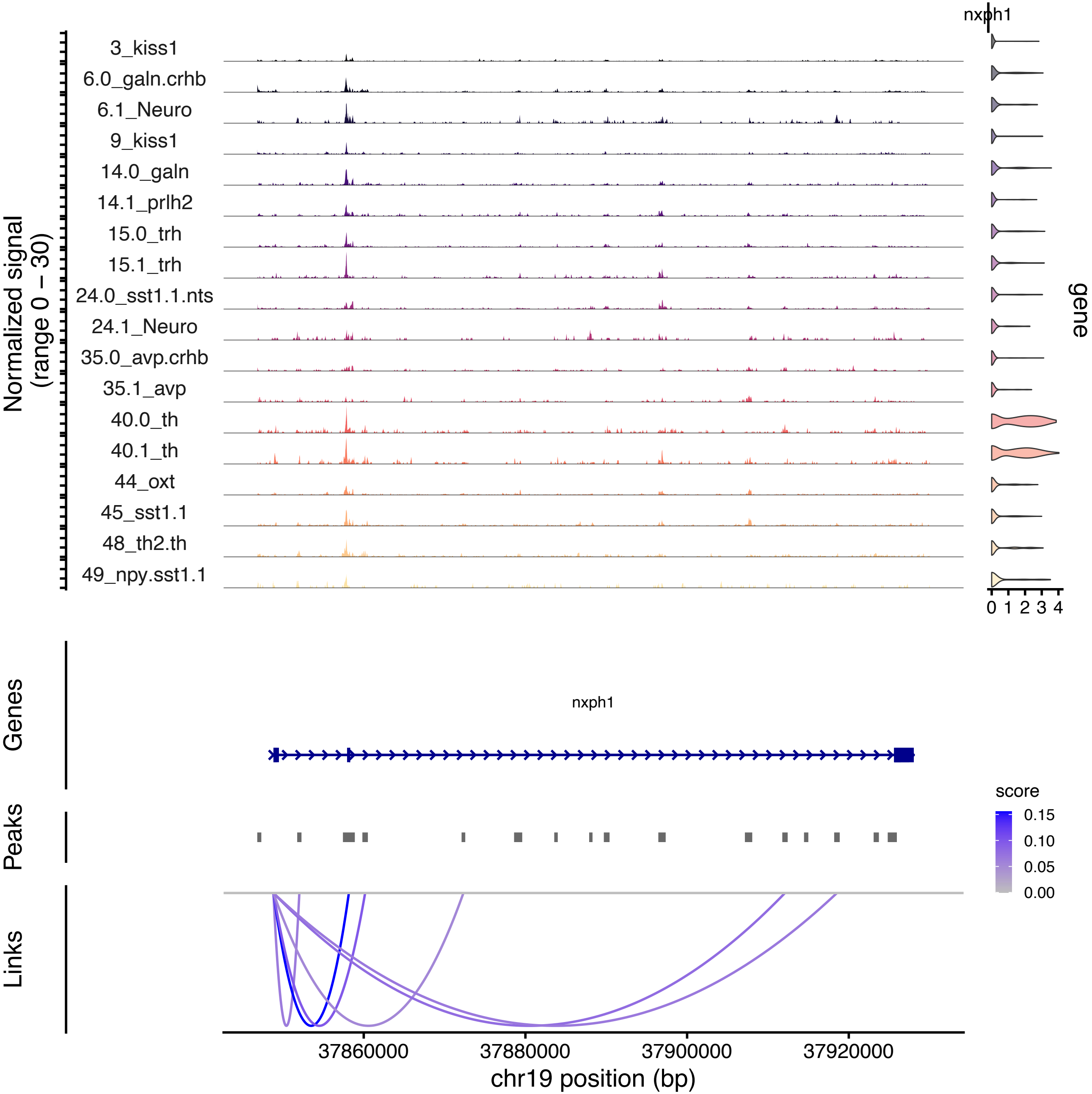

nxph1
Normalized signal (range 0 – 30)
3_kiss1
6.0_galn.crhb
6.1_Neuro
9_kiss1
14.0_galn
14.1_prlh2
15.0_trh
15.1_trh
24.0_sst1.1.nts
24.1_Neuro
35.0_avp.crhb
35.1_avp
40.0_th
40.1_th
44_oxt
45_sst1.1
48_th2.th
49_npy.sst1.1
gene
0 1 2 3 4
Genes
nxph1
Peaks
Links
score
0.15
0.10
0.05
0.00
37860000
37880000
37900000
37920000
chr19 position (bp)

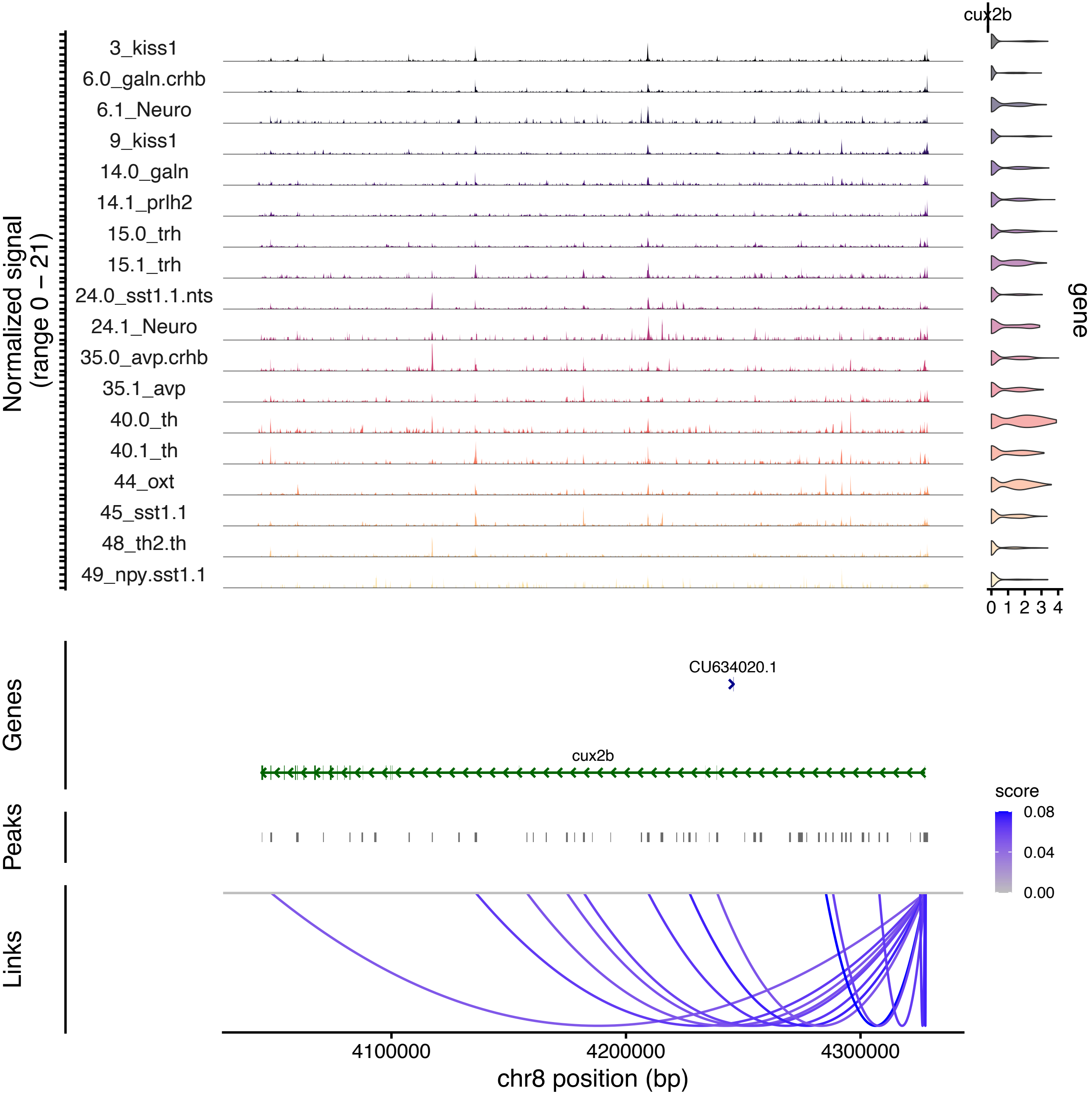

cux2b
Normalized signal
(range 0 – 21)
3_kiss1
6.0_galn.crhb
6.1_Neuro
9_kiss1
14.0_galn
14.1_prlh2
15.0_trh
15.1_trh
24.0_sst1.1.nts
24.1_Neuro
35.0_avp.crhb
35.1_avp
40.0_th
40.1_th
44_oxt
45_sst1.1
48_th2.th
49_npy.sst1.1
gene
0 1 2 3 4
Genes
CU634020.1
cux2b
Peaks
score
0.08
0.04
0.00
Links
4100000
4200000
4300000
chr8 position (bp)

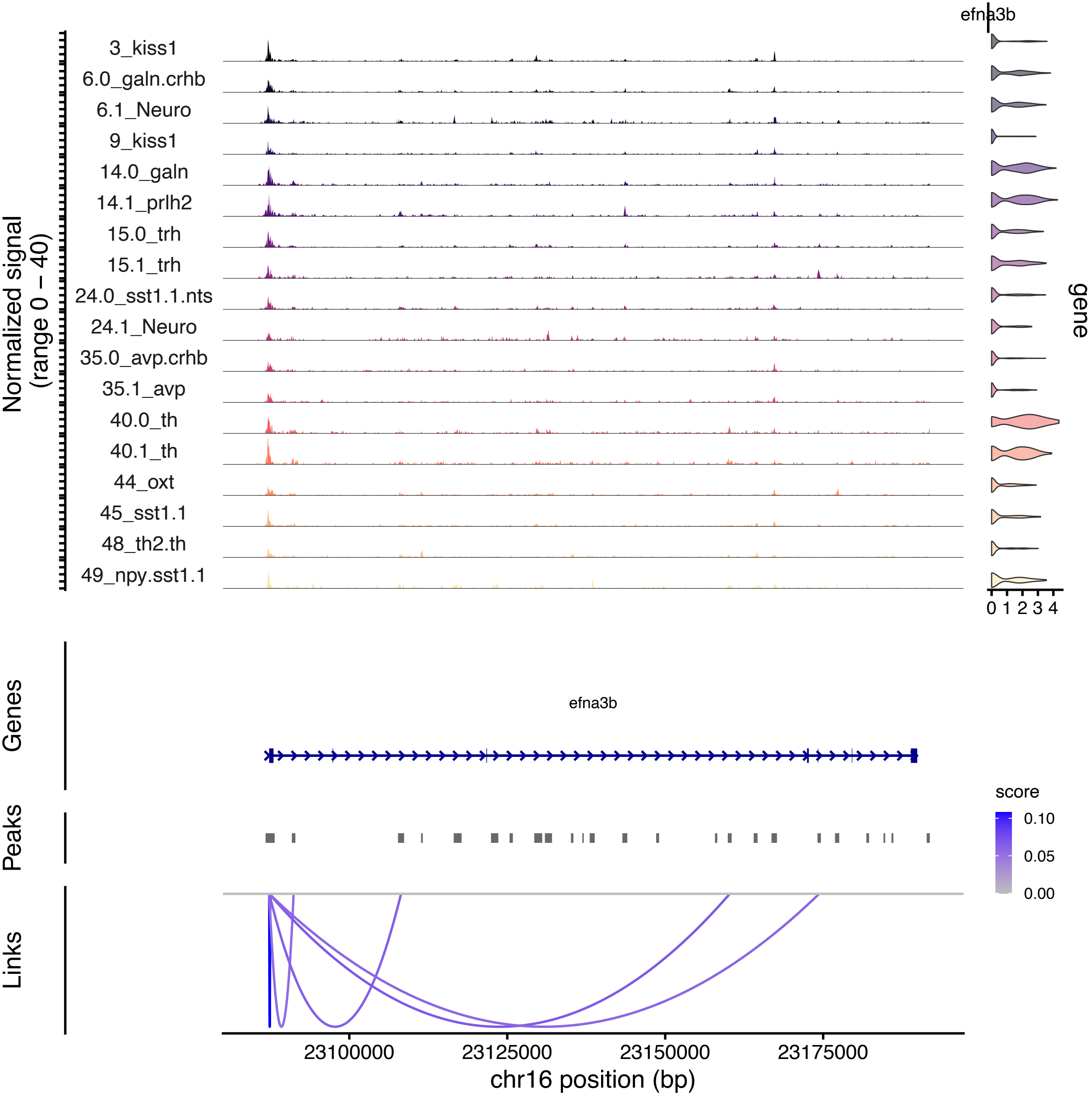

Normalized signal
(range 0 – 40)
3_kiss1
6.0_galn.crhb
6.1_Neuro
9_kiss1
14.0_galn
14.1_prlh2
15.0_trh
15.1_trh
24.0_sst1.1.nts
24.1_Neuro
35.0_avp.crhb
35.1_avp
40.0_th
40.1_th
44_oxt
45_sst1.1
48_th2.th
49_npy.sst1.1
efna3b
gene
0 1 2 3 4
Genes
efna3b
Peaks
score
0.10
0.05
0.00
Links
23100000
23125000
23150000
23175000
chr16 position (bp)

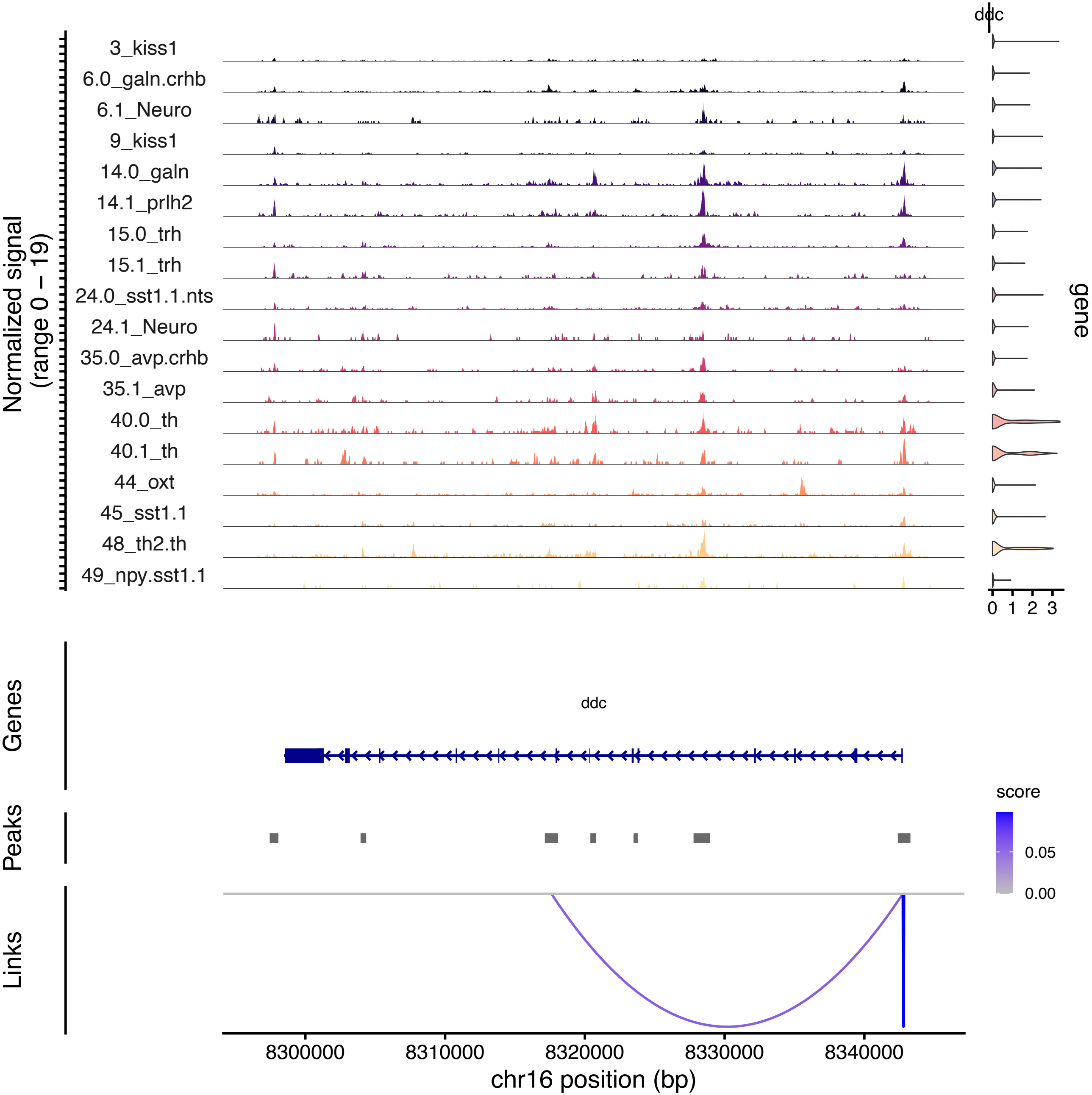

ddc
Normalized signal
(range 0 – 19)
3_kiss1
6.0_galn.crhb
6.1_Neuro
9_kiss1
14.0_galn
14.1_prlh2
15.0_trh
15.1_trh
24.0_sst1.1.nts
24.1_Neuro
35.0_avp.crhb
35.1_avp
40.0_th
40.1_th
44_oxt
45_sst1.1
48_th2.th
49_npy.sst1.1
gene
0 1 2 3
Genes
ddc
Peaks
Links
score
0.05
0.00
8300000 8310000 8320000 8330000 8340000
chr16 position (bp)

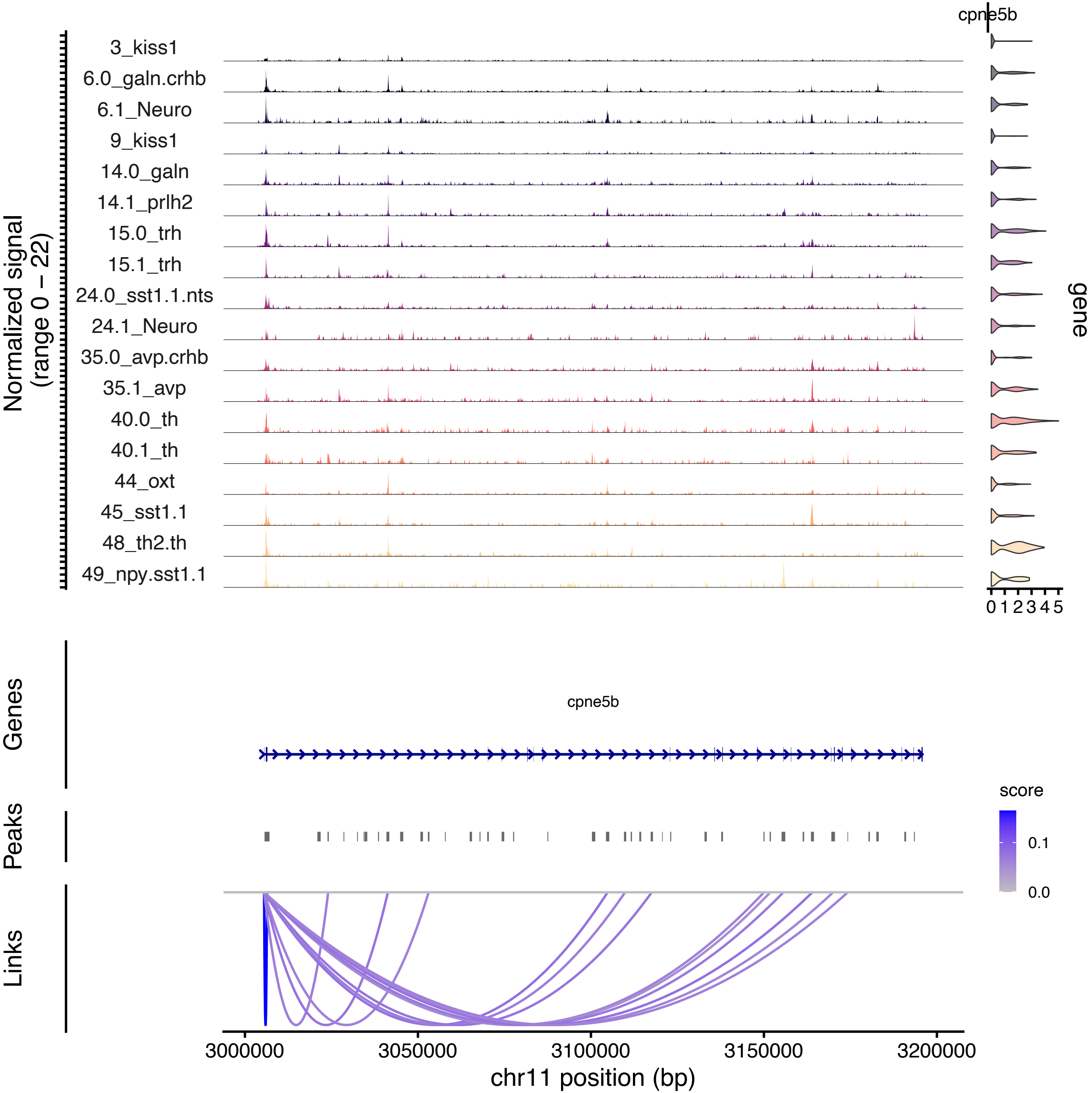

cpne5b
Normalized signal
(range 0 – 22)
3_kiss1
6.0_galn.crhb
6.1_Neuro
9_kiss1
14.0_galn
14.1_prlh2
15.0_trh
15.1_trh
24.0_sst1.1.nts
24.1_Neuro
35.0_avp.crhb
35.1_avp
40.0_th
40.1_th
44_oxt
45_sst1.1
48_th2.th
49_npy.sst1.1
gene
0 1 2 3 4 5
Genes
cpne5b
Peaks
score
0.1
0.0
Links
3000000 3050000 3100000 3150000 3200000
chr11 position (bp)

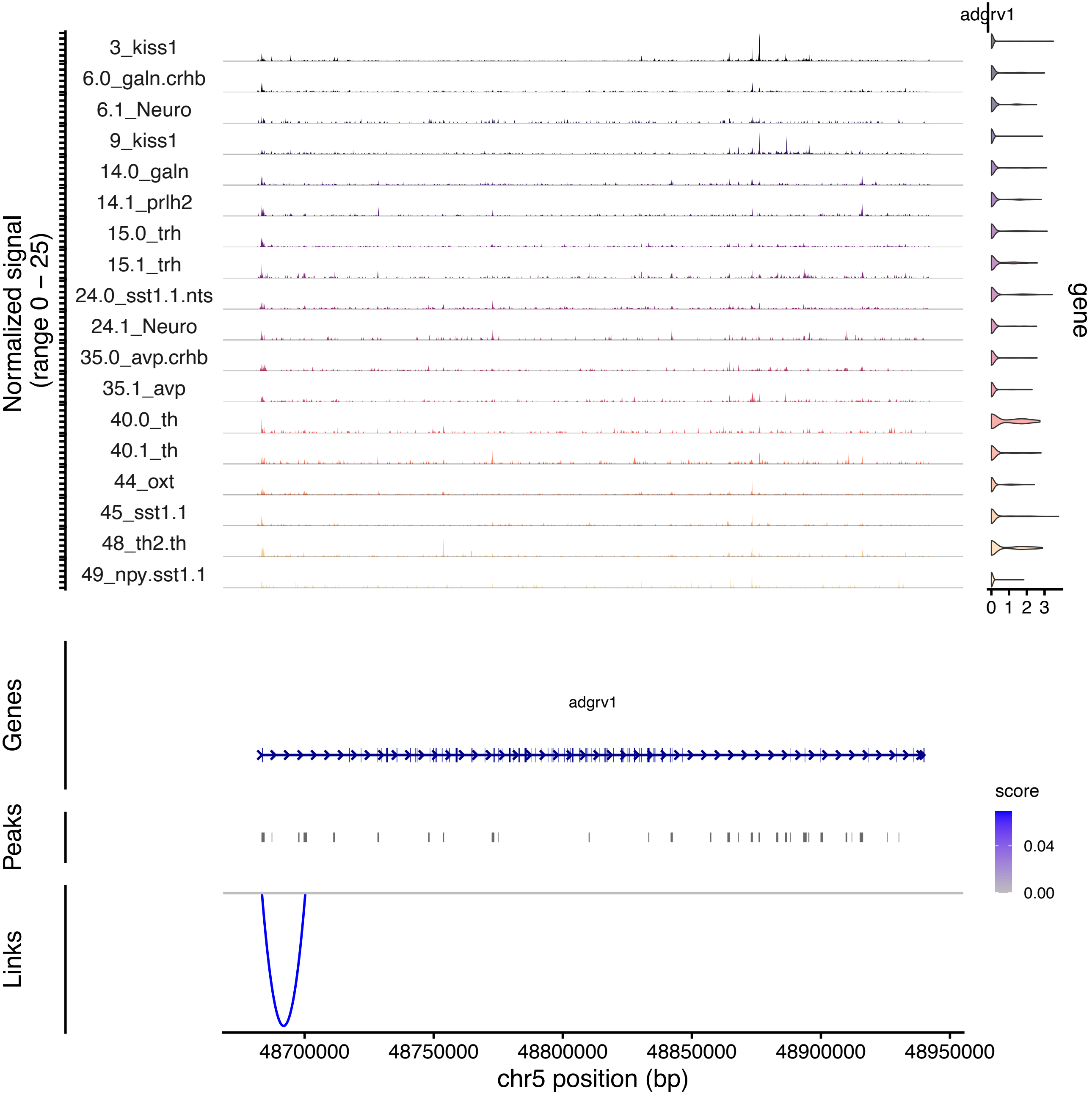

adgrv1
Normalized signal
(range 0 – 25)
3_kiss1
6.0_galn.crhb
6.1_Neuro
9_kiss1
14.0_galn
14.1_prlh2
15.0_trh
15.1_trh
24.0_sst1.1.nts
24.1_Neuro
35.0_avp.crhb
35.1_avp
40.0_th
40.1_th
44_oxt
45_sst1.1
48_th2.th
49_npy.sst1.1
gene
0 1 2 3
Genes
adgrv1
Peaks
Links
score
0.04
0.00
48700000 48750000 48800000 48850000 48900000 48950000
chr5 position (bp)

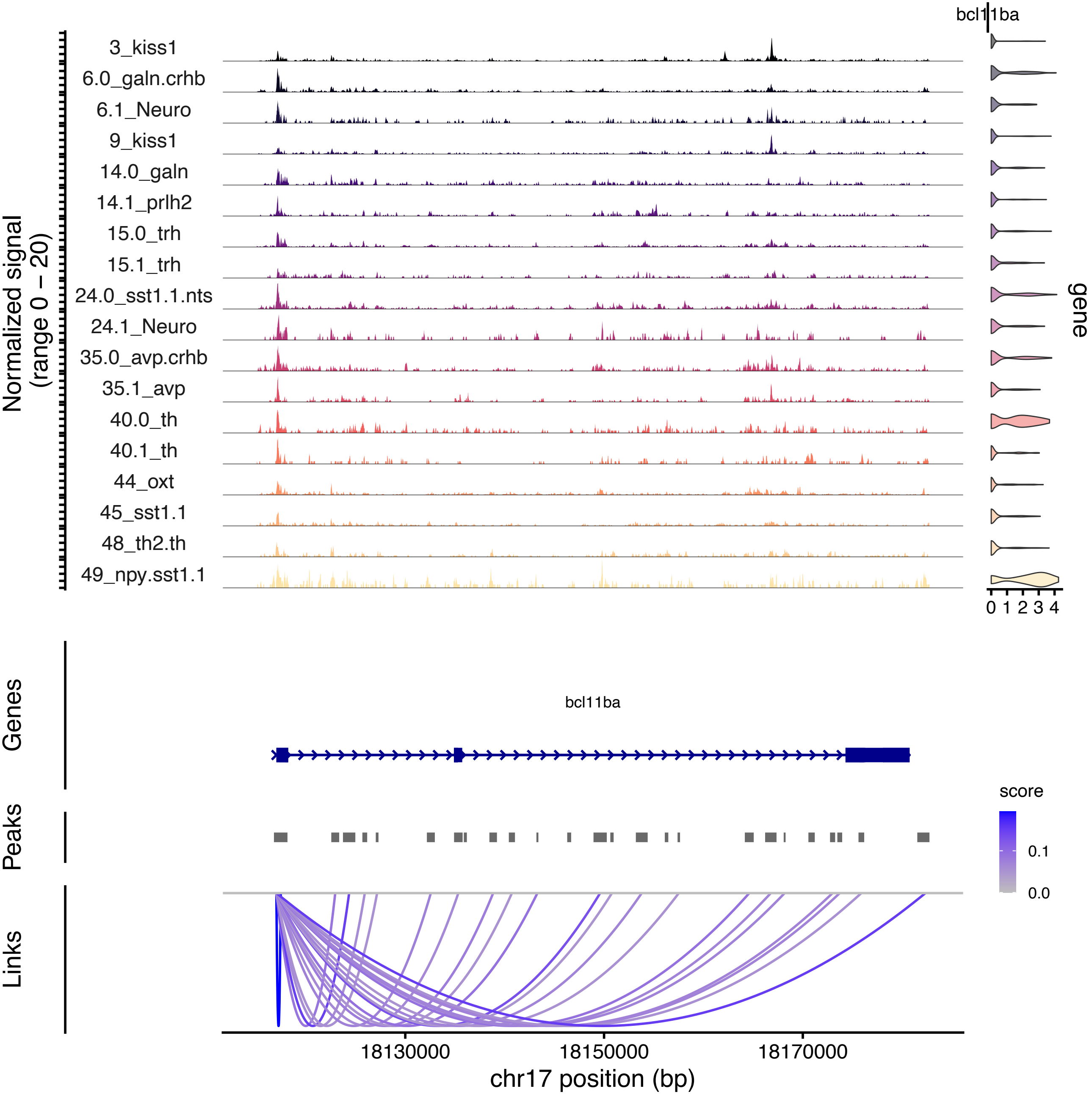

bcl11ba
Normalized signal
(range 0 – 20)
3_kiss1
6.0_galn.crhb
6.1_Neuro
9_kiss1
14.0_galn
14.1_prlh2
15.0_trh
15.1_trh
24.0_sst1.1.nts
24.1_Neuro
35.0_avp.crhb
35.1_avp
40.0_th
40.1_th
44_oxt
45_sst1.1
48_th2.th
49_npy.sst1.1
gene
0 1 2 3 4
Genes
bcl11ba
Peaks
score
0.1
0.0
Links
18130000
18150000
18170000
chr17 position (bp)

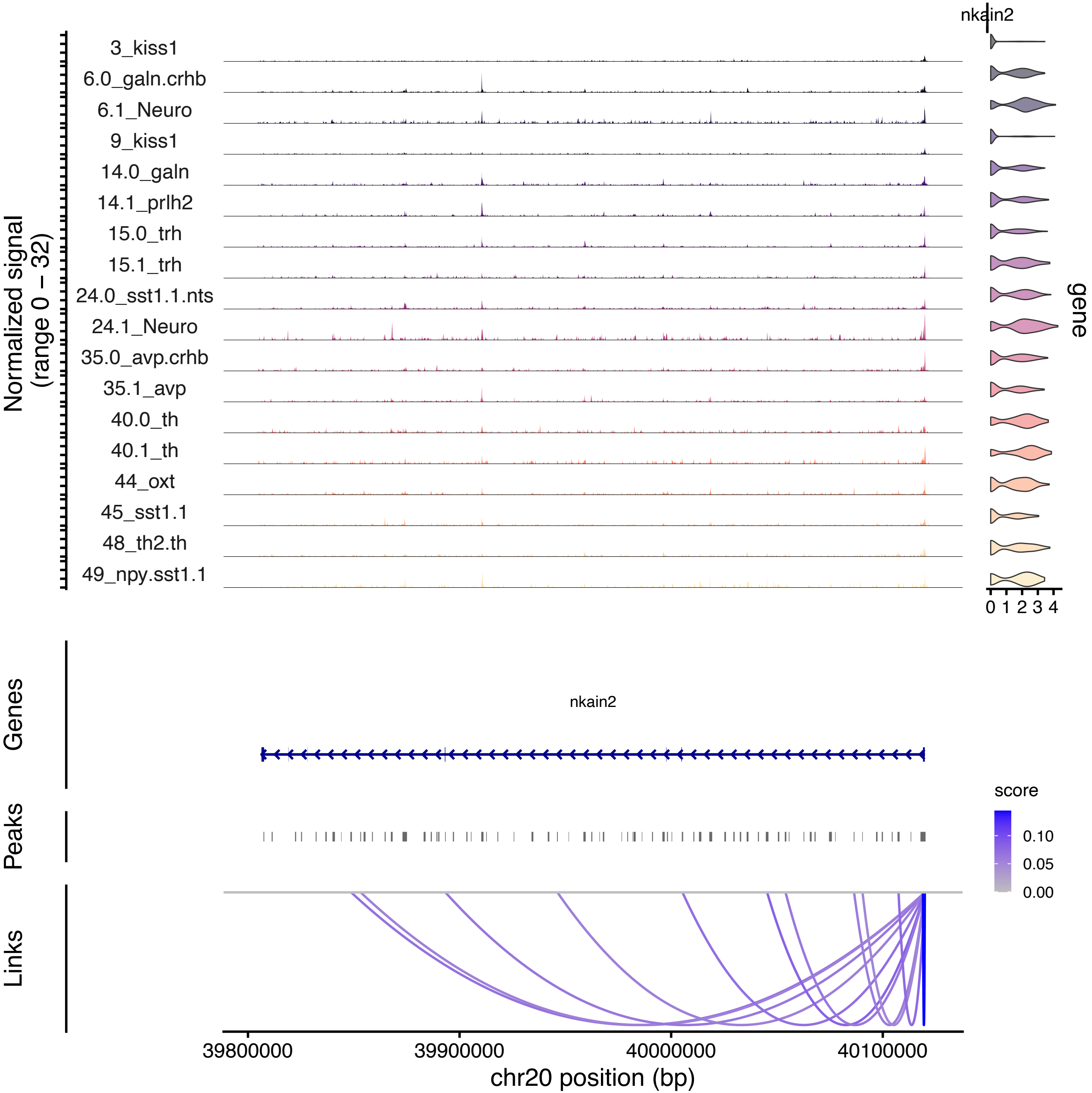

nkain2
Normalized signal
(range 0 – 32)
3_kiss1
6.0_galn.crhb
6.1_Neuro
9_kiss1
14.0_galn
14.1_prlh2
15.0_trh
15.1_trh
24.0_sst1.1.nts
24.1_Neuro
35.0_avp.crhb
35.1_avp
40.0_th
40.1_th
44_oxt
45_sst1.1
48_th2.th
49_npy.sst1.1
gene
0 1 2 3 4
Genes
nkain2
Peaks
score
0.10
0.05
0.00
Links
39800000
39900000
40000000
40100000
chr20 position (bp)

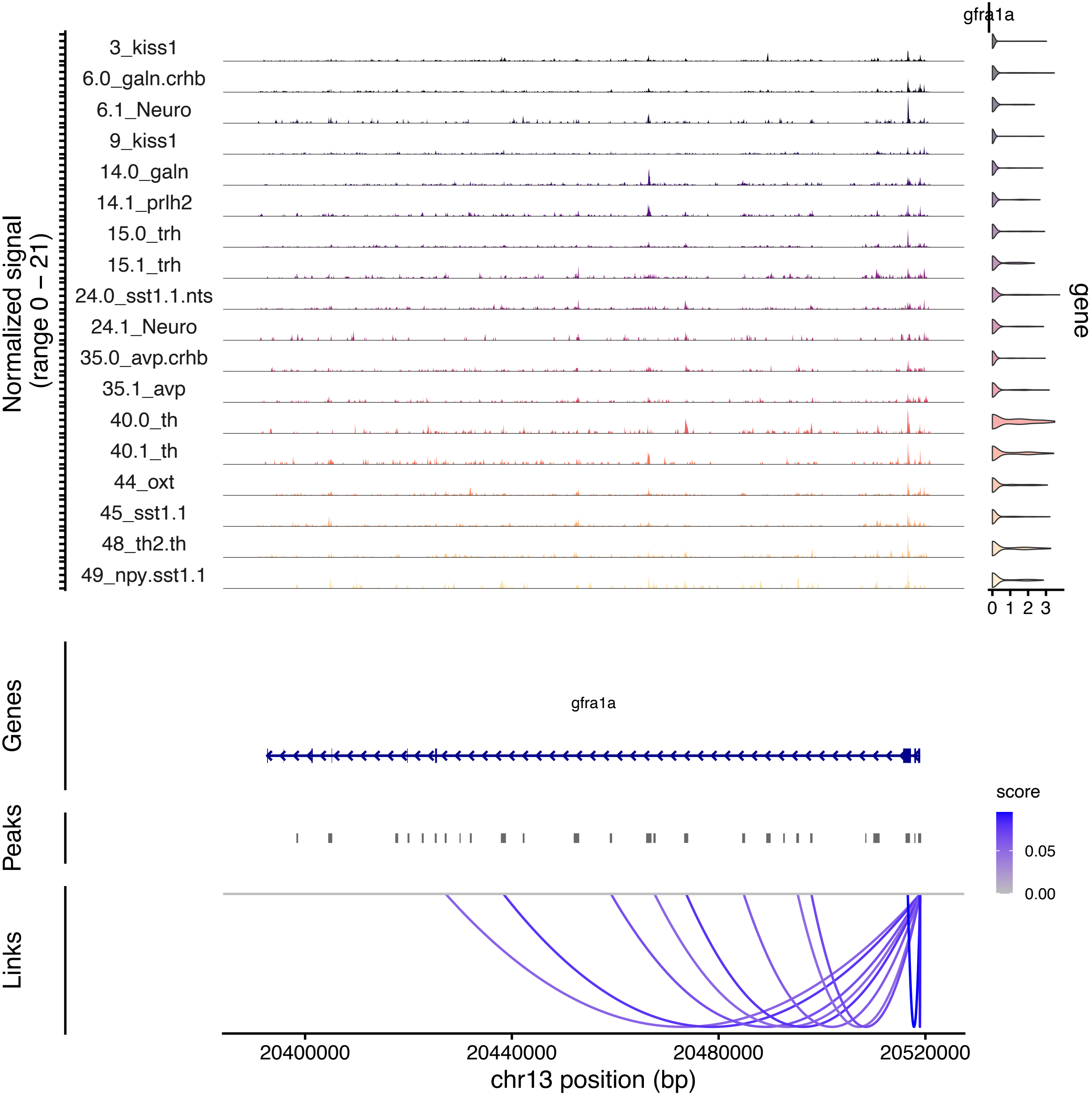

gfra1a
Normalized signal
(range 0 – 21)
3_kiss1
6.0_galn.crhb
6.1_Neuro
9_kiss1
14.0_galn
14.1_prlh2
15.0_trh
15.1_trh
24.0_sst1.1.nts
24.1_Neuro
35.0_avp.crhb
35.1_avp
40.0_th
40.1_th
44_oxt
45_sst1.1
48_th2.th
49_npy.sst1.1
gene
0 1 2 3
Genes
gfra1a
Peaks
score
0.05
0.00
Links
20400000
20440000
20480000
20520000
chr13 position (bp)

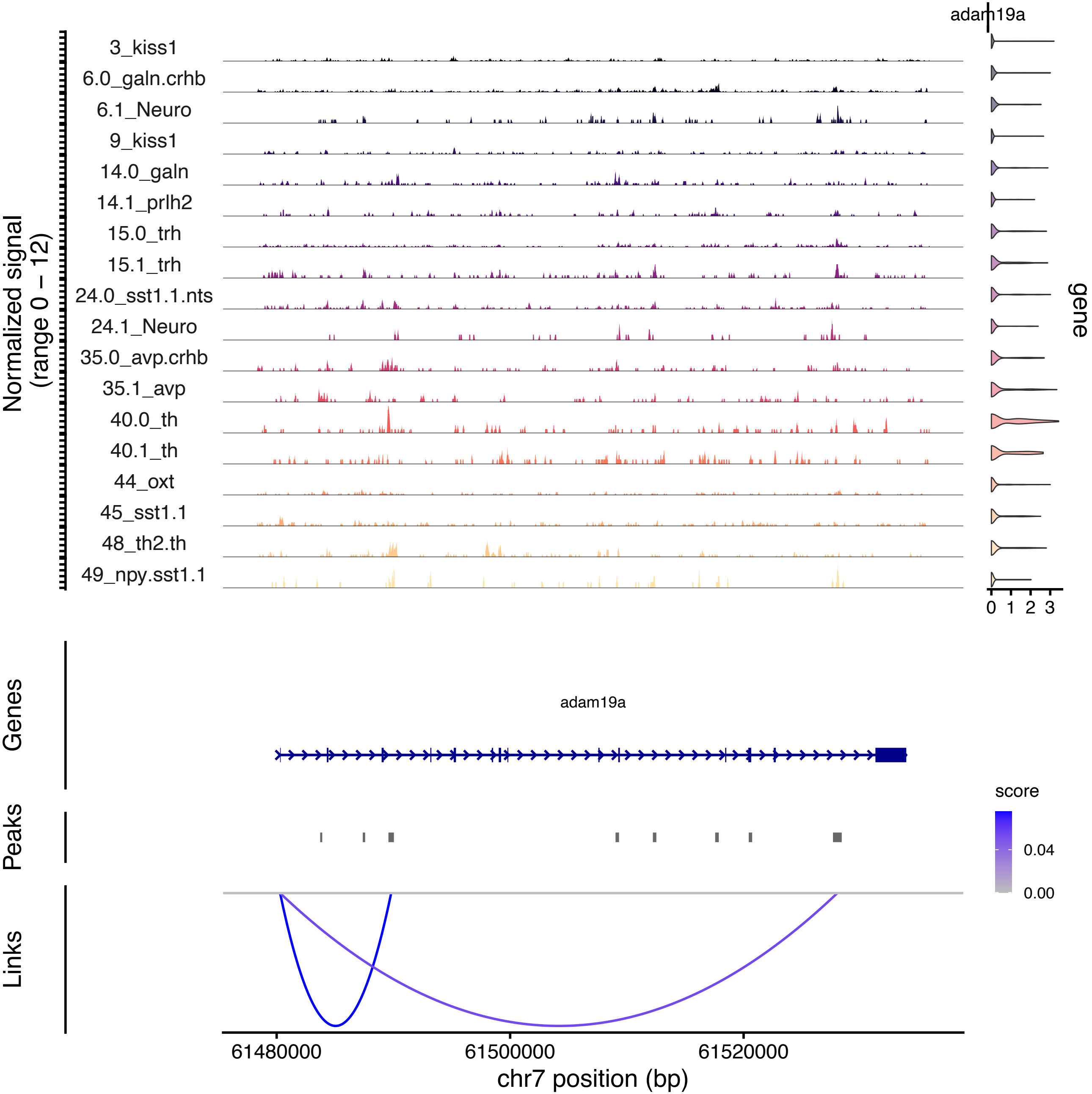

adam19a
Normalized signal
(range 0 – 12)
3_kiss1
6.0_galn.crhb
6.1_Neuro
9_kiss1
14.0_galn
14.1_prlh2
15.0_trh
15.1_trh
24.0_sst1.1.nts
24.1_Neuro
35.0_avp.crhb
35.1_avp
40.0_th
40.1_th
44_oxt
45_sst1.1
48_th2.th
49_npy.sst1.1
gene
0 1 2 3
Genes
adam19a
Peaks
score
0.04
0.00
Links
61480000
61500000
61520000
chr7 position (bp)

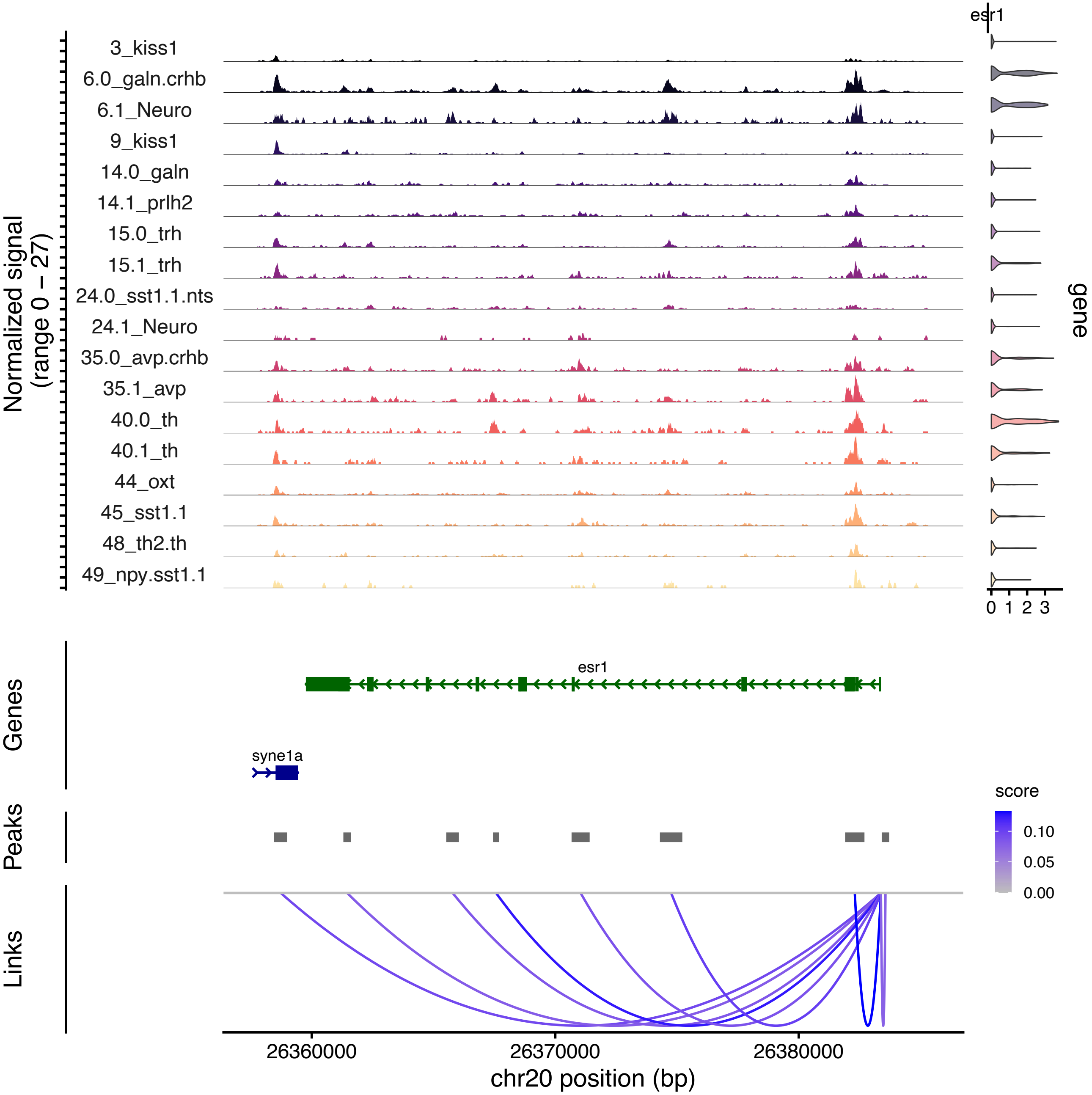

Normalized signal
(range 0 – 27)
3_kiss1
6.0_galn.crhb
6.1_Neuro
9_kiss1
14.0_galn
14.1_prlh2
15.0_trh
15.1_trh
24.0_sst1.1.nts
24.1_Neuro
35.0_avp.crhb
35.1_avp
40.0_th
40.1_th
44_oxt
45_sst1.1
48_th2.th
49_npy.sst1.1
esr1
gene
0 1 2 3
Genes
esr1
syne1a
Peaks
Links
score
0.10
0.05
0.00
26360000
26370000
26380000
chr20 position (bp)

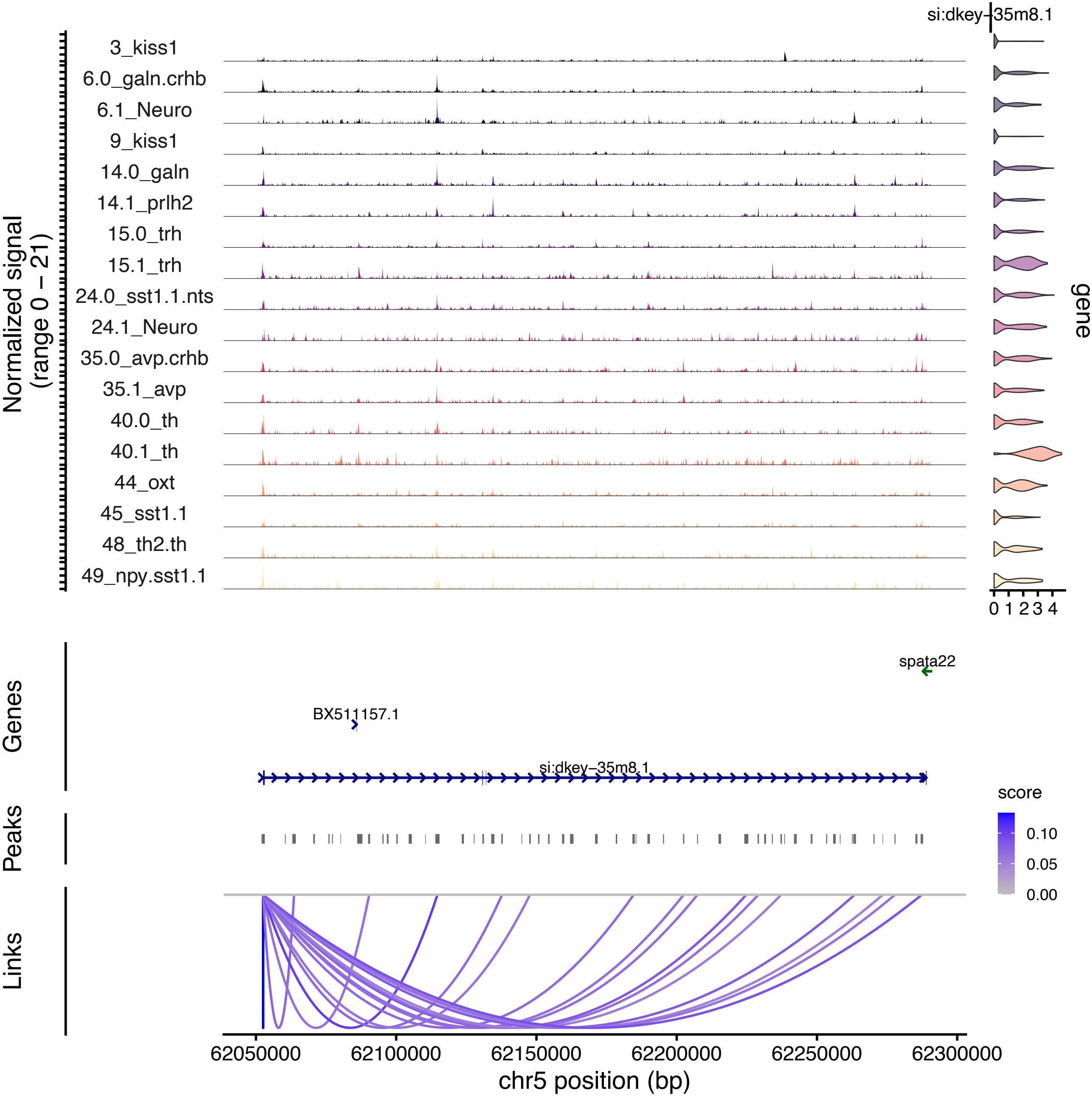

si:dkey–35m8.1
Normalized signal
(range 0 – 21)
3_kiss1
6.0_galn.crhb
6.1_Neuro
9_kiss1
14.0_galn
14.1_prlh2
15.0_trh
15.1_trh
24.0_sst1.1.nts
24.1_Neuro
35.0_avp.crhb
35.1_avp
40.0_th
40.1_th
44_oxt
45_sst1.1
48_th2.th
49_npy.sst1.1
gene
0 1 2 3 4
Genes
spata22
BX511157.1
si:dkey–35m8.1
Peaks
score
0.10
0.05
0.00
Links
62050000 62100000 62150000 62200000 62250000 62300000
chr5 position (bp)

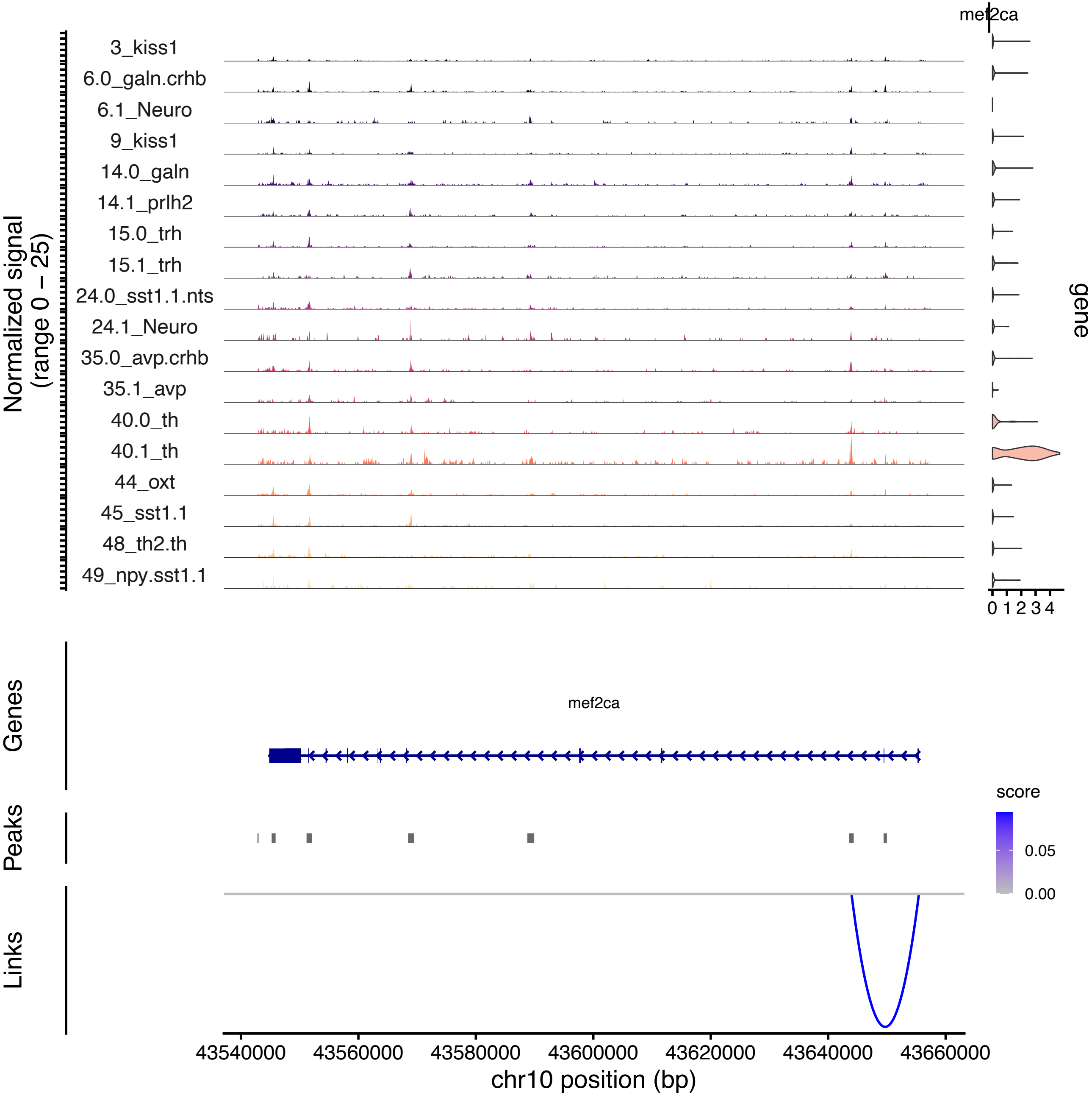

mef2ca
Normalized signal
(range 0 – 25)
3_kiss1
6.0_galn.crhb
6.1_Neuro
9_kiss1
14.0_galn
14.1_prlh2
15.0_trh
15.1_trh
24.0_sst1.1.nts
24.1_Neuro
35.0_avp.crhb
35.1_avp
40.0_th
40.1_th
44_oxt
45_sst1.1
48_th2.th
49_npy.sst1.1
gene
0 1 2 3 4
Genes
mef2ca
Peaks
score
0.05
0.00
Links
43540000 43560000 43580000 43600000 43620000 43640000 43660000
chr10 position (bp)

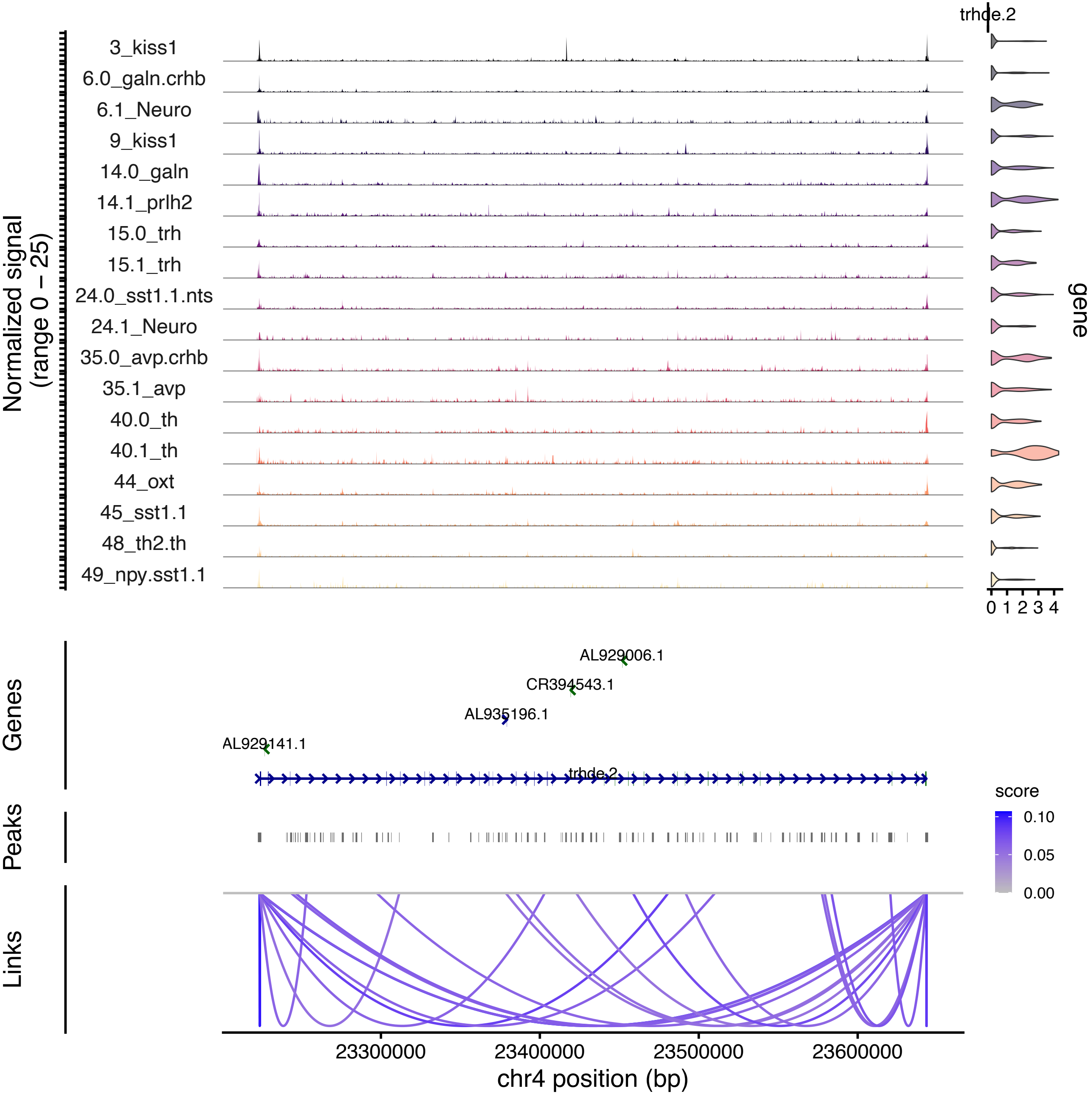

trhde.2
Normalized signal
(range 0 – 25)
3_kiss1
6.0_galn.crhb
6.1_Neuro
9_kiss1
14.0_galn
14.1_prlh2
15.0_trh
15.1_trh
24.0_sst1.1.nts
24.1_Neuro
35.0_avp.crhb
35.1_avp
40.0_th
40.1_th
44_oxt
45_sst1.1
48_th2.th
49_npy.sst1.1
gene
0 1 2 3 4
Genes
AL929006.1
CR394543.1
AL935196.1
AL929141.1
trhde.2
Peaks
score
0.10
0.05
0.00
Links
23300000
23400000
23500000
23600000
chr4 position (bp)

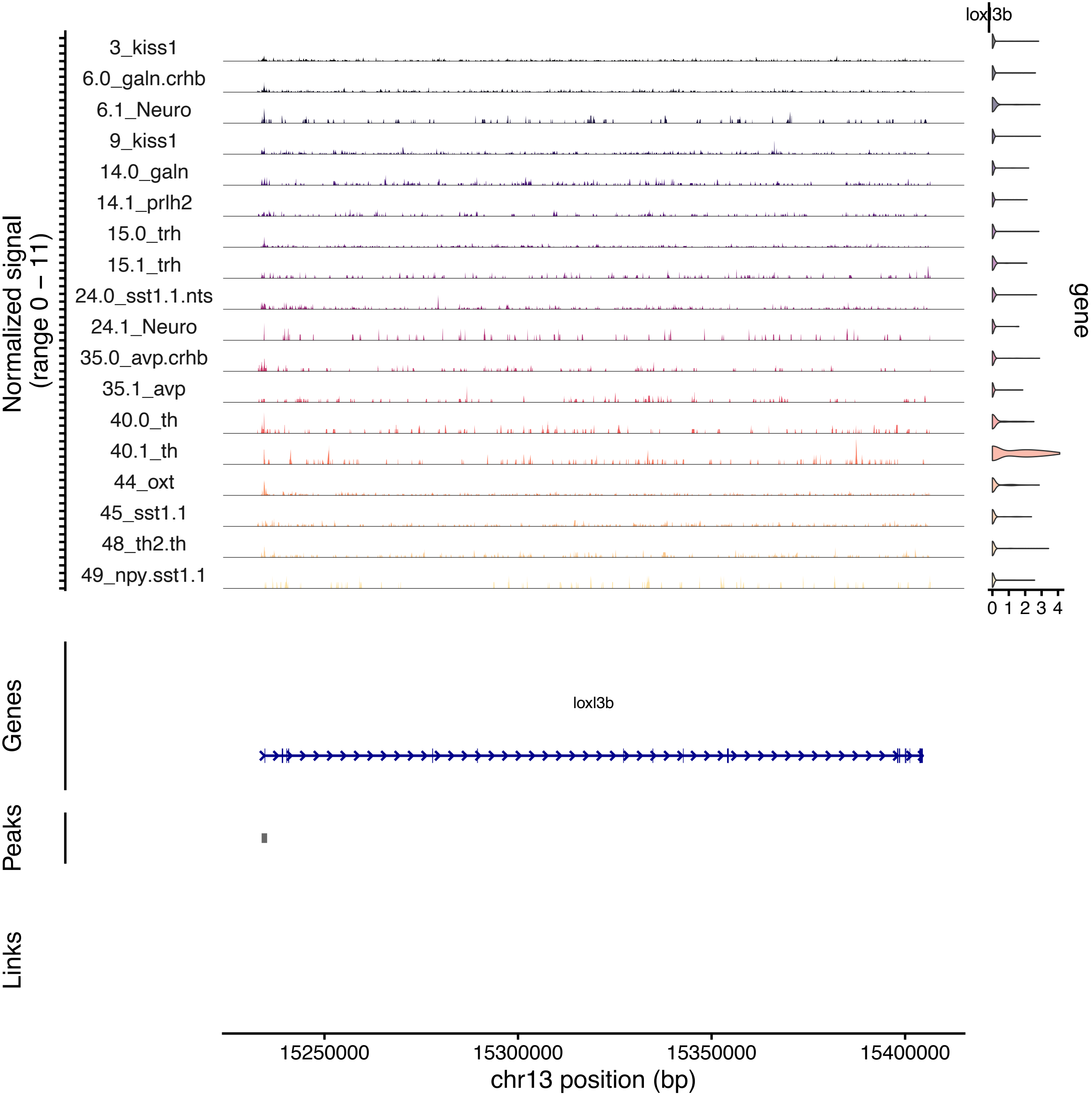

loxl3b
Normalized signal
(range 0 – 11)
3_kiss1
6.0_galn.crhb
6.1_Neuro
9_kiss1
14.0_galn
14.1_prlh2
15.0_trh
15.1_trh
24.0_sst1.1.nts
24.1_Neuro
35.0_avp.crhb
35.1_avp
40.0_th
40.1_th
44_oxt
45_sst1.1
48_th2.th
49_npy.sst1.1
gene
0 1 2 3 4
Genes
loxl3b
Peaks
Links
15250000
15300000
15350000
15400000
chr13 position (bp)

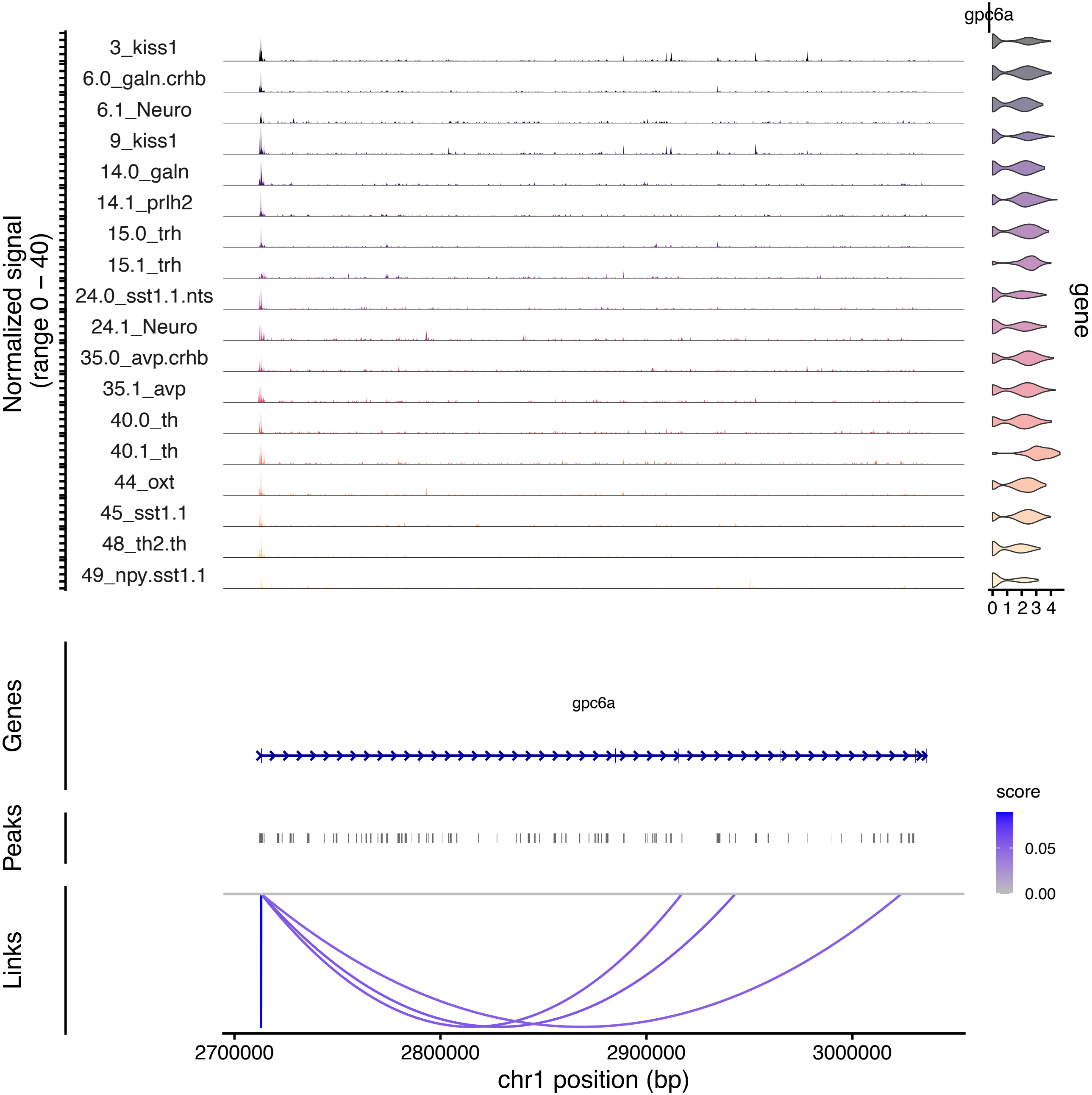

gpc6a
Normalized signal
(range 0 – 40)
3_kiss1
6.0_galn.crhb
6.1_Neuro
9_kiss1
14.0_galn
14.1_prlh2
15.0_trh
15.1_trh
24.0_sst1.1.nts
24.1_Neuro
35.0_avp.crhb
35.1_avp
40.0_th
40.1_th
44_oxt
45_sst1.1
48_th2.th
49_npy.sst1.1
gene
0 1 2 3 4
Genes
gpc6a
Peaks
Links
score
0.05
0.00
2700000
2800000
2900000
3000000
chr1 position (bp)

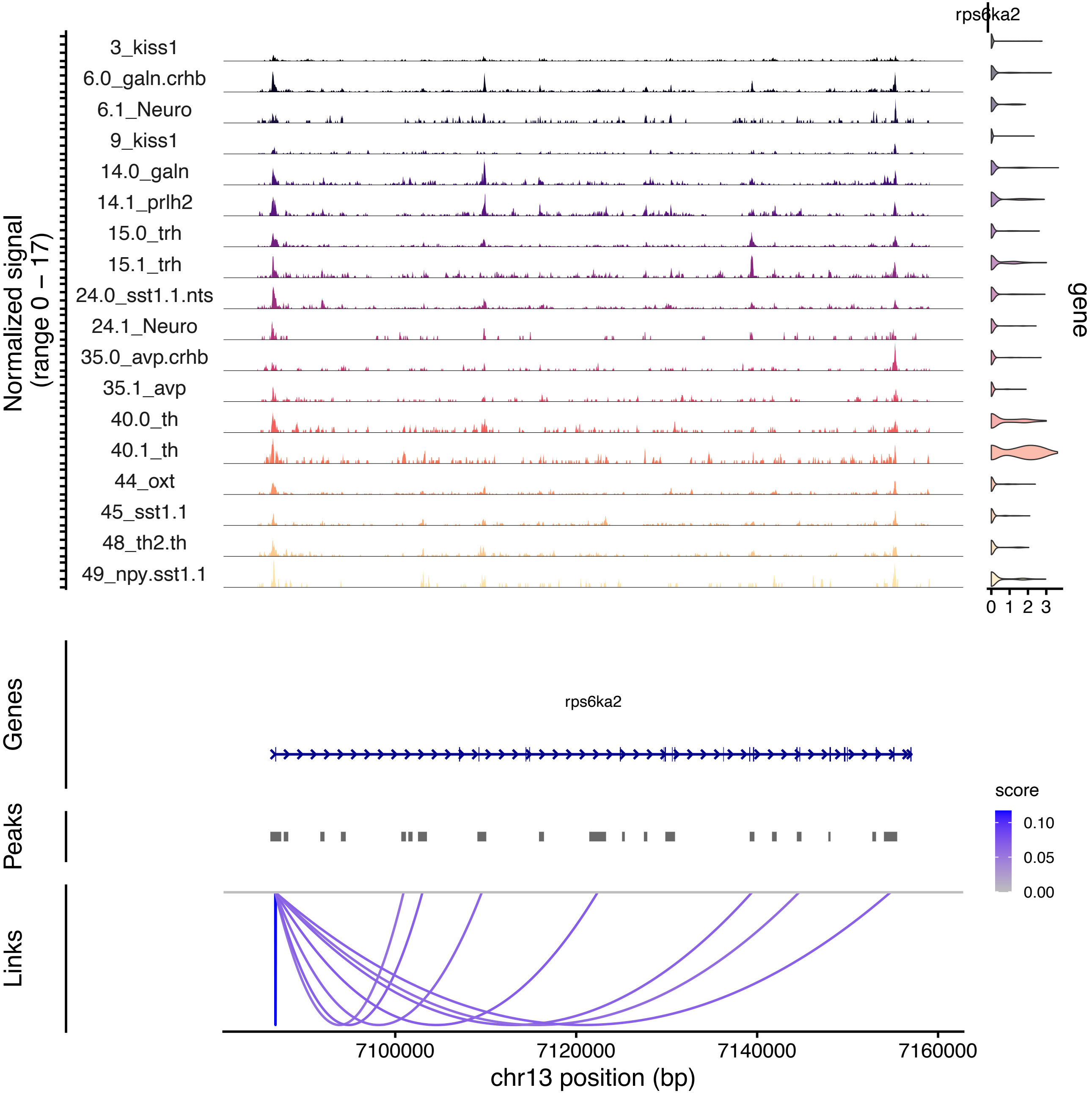

rps6ka2
Normalized signal
(range 0 – 17)
3_kiss1
6.0_galn.crhb
6.1_Neuro
9_kiss1
14.0_galn
14.1_prlh2
15.0_trh
15.1_trh
24.0_sst1.1.nts
24.1_Neuro
35.0_avp.crhb
35.1_avp
40.0_th
40.1_th
44_oxt
45_sst1.1
48_th2.th
49_npy.sst1.1
gene
0 1 2 3
Genes
rps6ka2
Peaks
score
0.10
0.05
0.00
Links
7100000 7120000 7140000 7160000
chr13 position (bp)

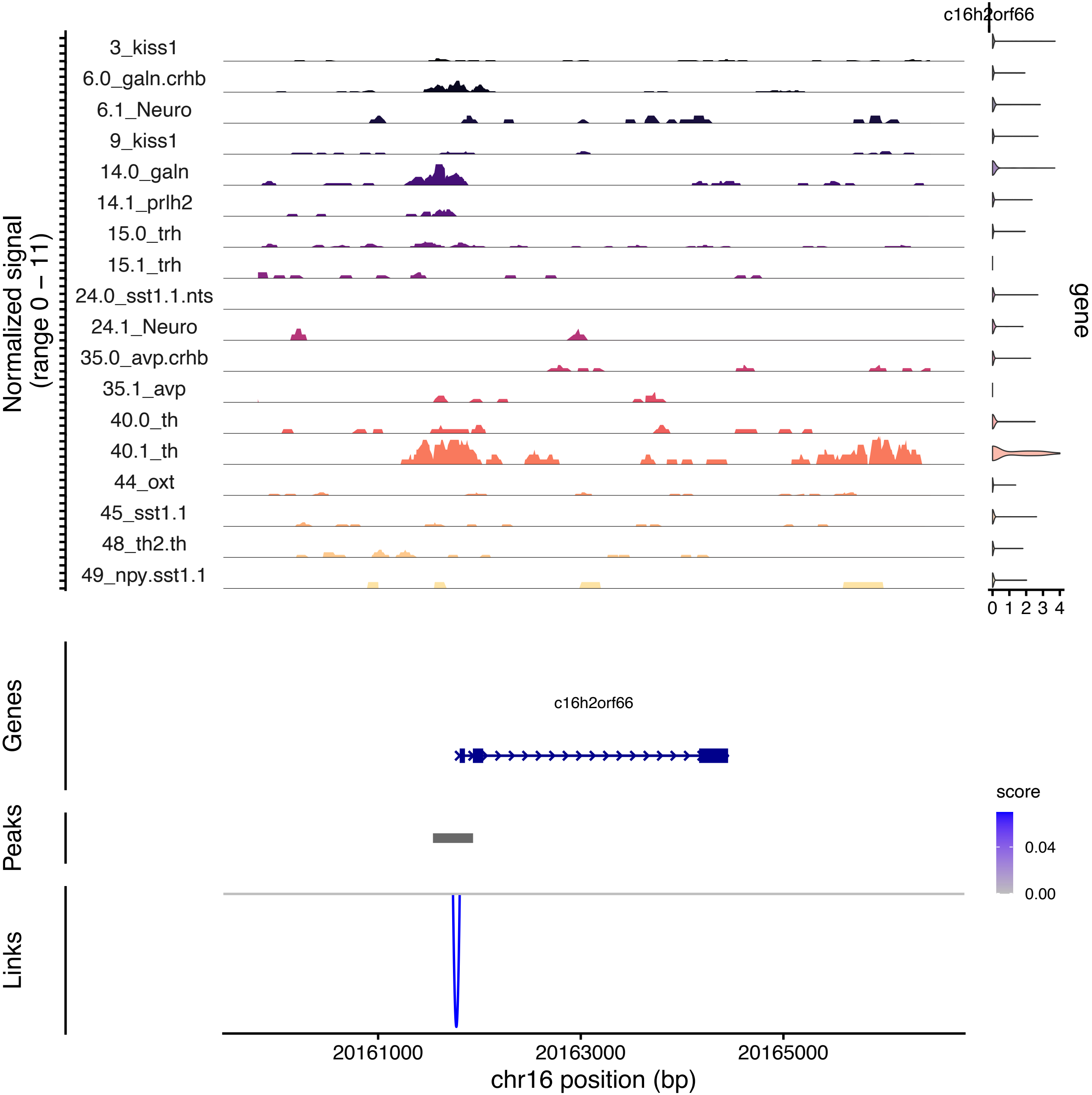

c16h2orf66
Normalized signal
(range 0 – 11)
3_kiss1
6.0_galn.crhb
6.1_Neuro
9_kiss1
14.0_galn
14.1_prlh2
15.0_trh
15.1_trh
24.0_sst1.1.nts
24.1_Neuro
35.0_avp.crhb
35.1_avp
40.0_th
40.1_th
44_oxt
45_sst1.1
48_th2.th
49_npy.sst1.1
gene
0 1 2 3 4
Genes
c16h2orf66
Peaks
Links
score
0.04
0.00
20161000
20163000
20165000
chr16 position (bp)

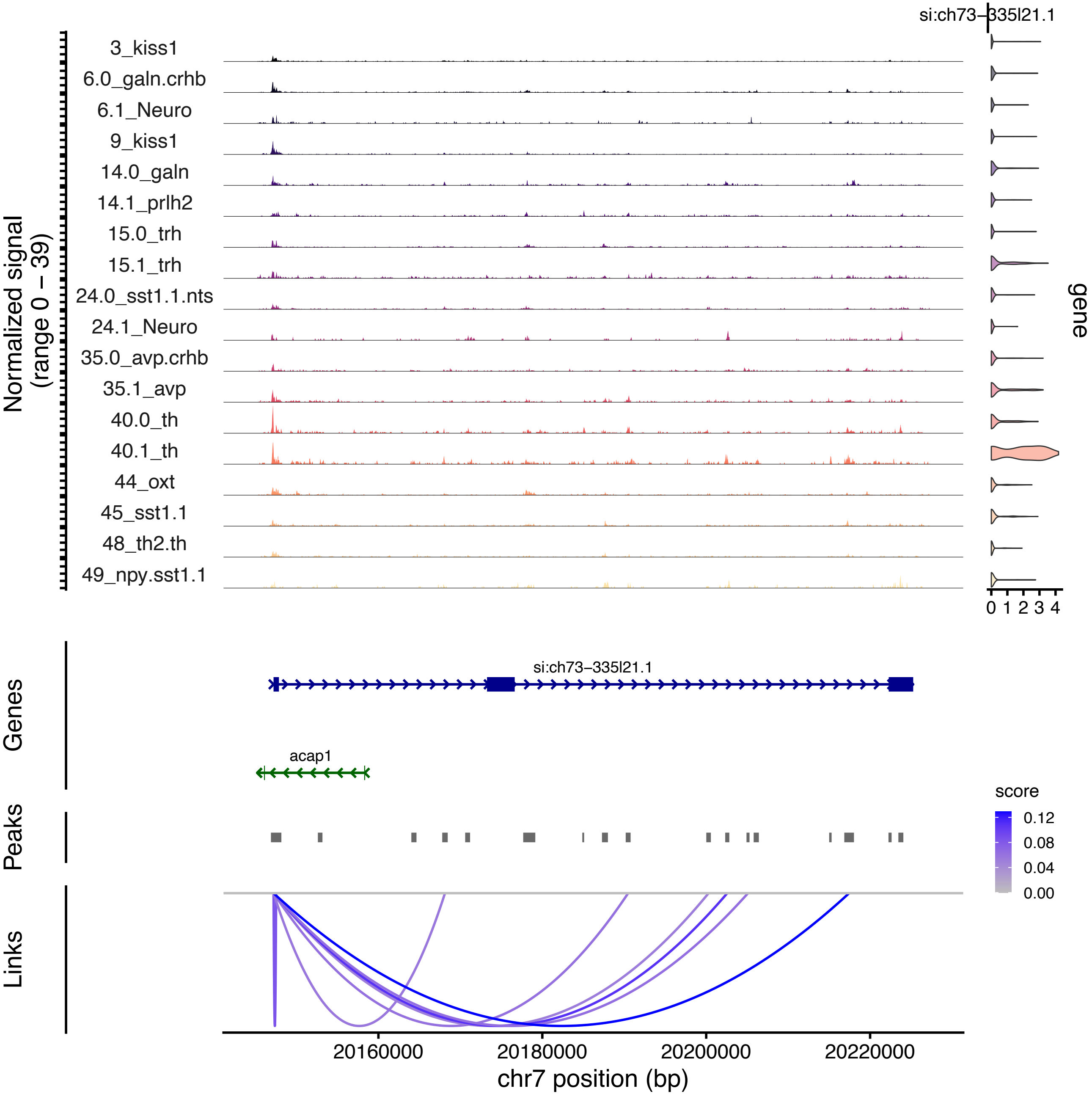

si:ch73–335l21.1
Normalized signal
(range 0 – 39)
3_kiss1
6.0_galn.crhb
6.1_Neuro
9_kiss1
14.0_galn
14.1_prlh2
15.0_trh
15.1_trh
24.0_sst1.1.nts
24.1_Neuro
35.0_avp.crhb
35.1_avp
40.0_th
40.1_th
44_oxt
45_sst1.1
48_th2.th
49_npy.sst1.1
gene
0 1 2 3 4
Genes
si:ch73–335l21.1
acap1
Peaks
score
0.12
0.08
0.04
0.00
Links
20160000
20180000
20200000
20220000
chr7 position (bp)

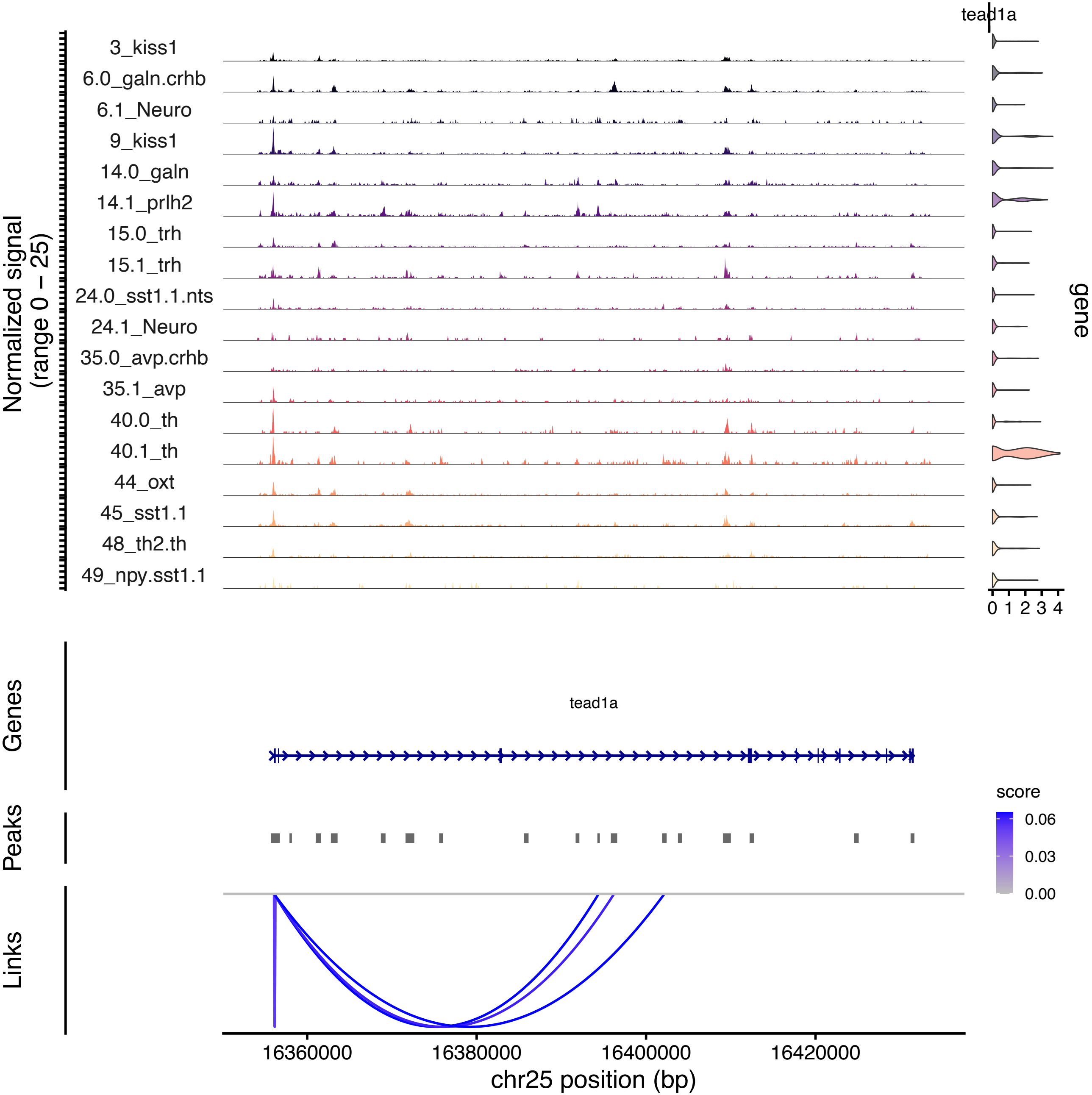

Normalized signal
(range 0 – 25)
3_kiss1
6.0_galn.crhb
6.1_Neuro
9_kiss1
14.0_galn
14.1_prlh2
15.0_trh
15.1_trh
24.0_sst1.1.nts
24.1_Neuro
35.0_avp.crhb
35.1_avp
40.0_th
40.1_th
44_oxt
45_sst1.1
48_th2.th
49_npy.sst1.1
tead1a
gene
0 1 2 3 4
Genes
tead1a
Peaks
Links
score
0.06
0.03
0.00
16360000
16380000
16400000
16420000
chr25 position (bp)

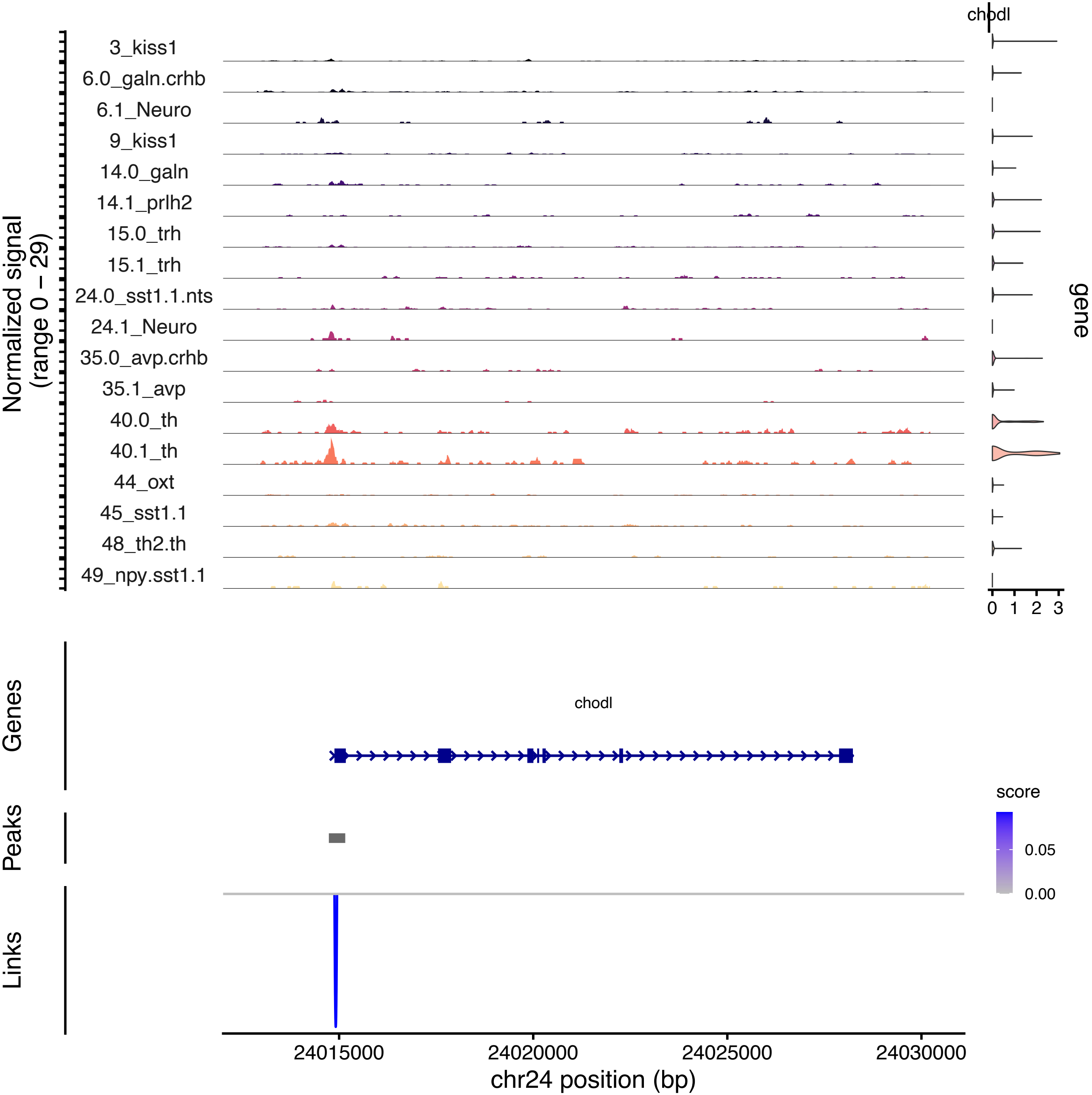

chodl
Normalized signal
(range 0 – 29)
3_kiss1
6.0_galn.crhb
6.1_Neuro
9_kiss1
14.0_galn
14.1_prlh2
15.0_trh
15.1_trh
24.0_sst1.1.nts
24.1_Neuro
35.0_avp.crhb
35.1_avp
40.0_th
40.1_th
44_oxt
45_sst1.1
48_th2.th
49_npy.sst1.1
gene
0 1 2 3
Genes
chodl
Peaks
Links
score
0.05
0.00
24015000 24020000 24025000 24030000
chr24 position (bp)

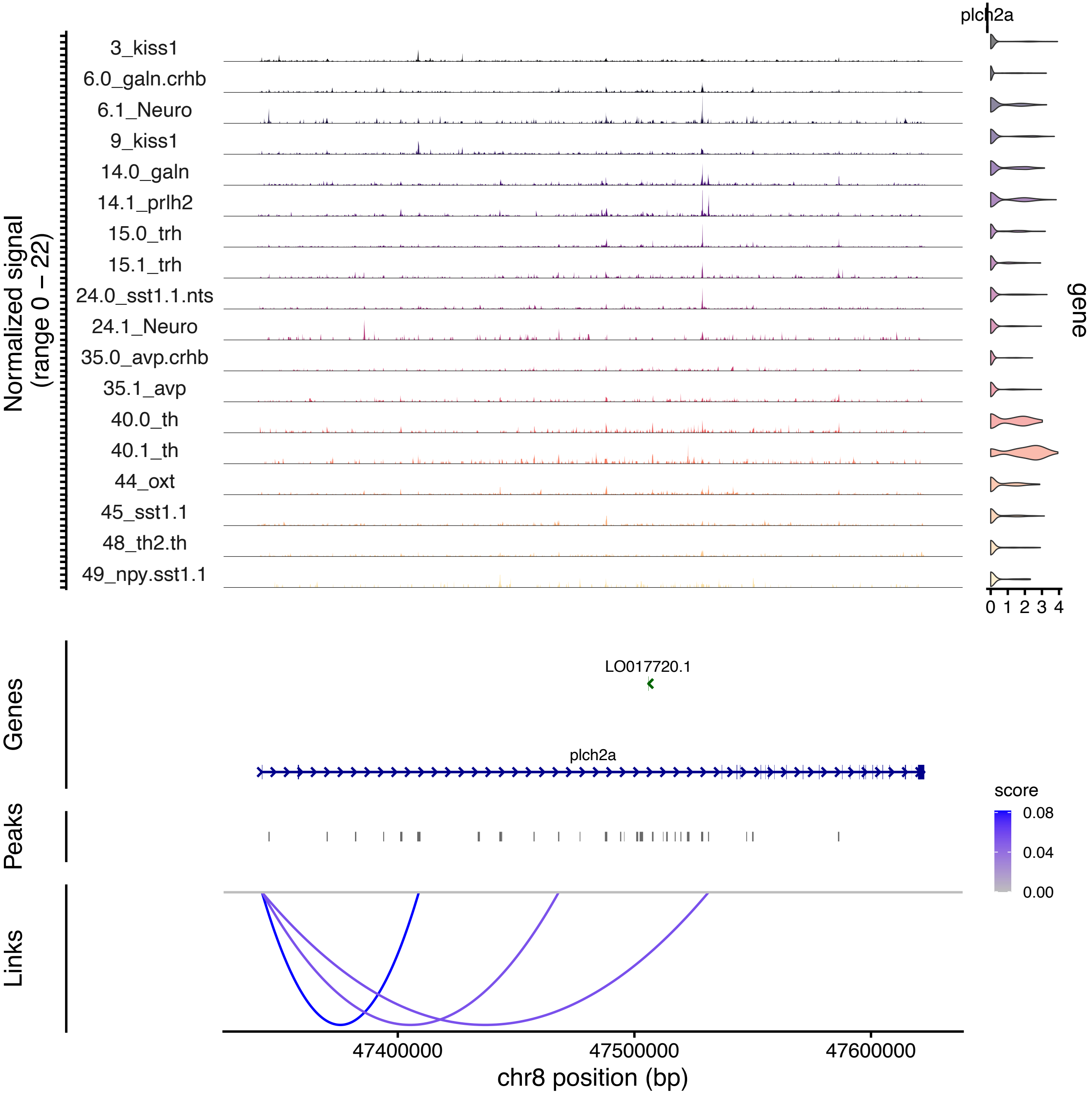

plch2a
Normalized signal
(range 0 – 22)
3_kiss1
6.0_galn.crhb
6.1_Neuro
9_kiss1
14.0_galn
14.1_prlh2
15.0_trh
15.1_trh
24.0_sst1.1.nts
24.1_Neuro
35.0_avp.crhb
35.1_avp
40.0_th
40.1_th
44_oxt
45_sst1.1
48_th2.th
49_npy.sst1.1
gene
0 1 2 3 4
Genes
LO017720.1
plch2a
Peaks
score
0.08
0.04
0.00
Links
47400000
47500000
47600000
chr8 position (bp)

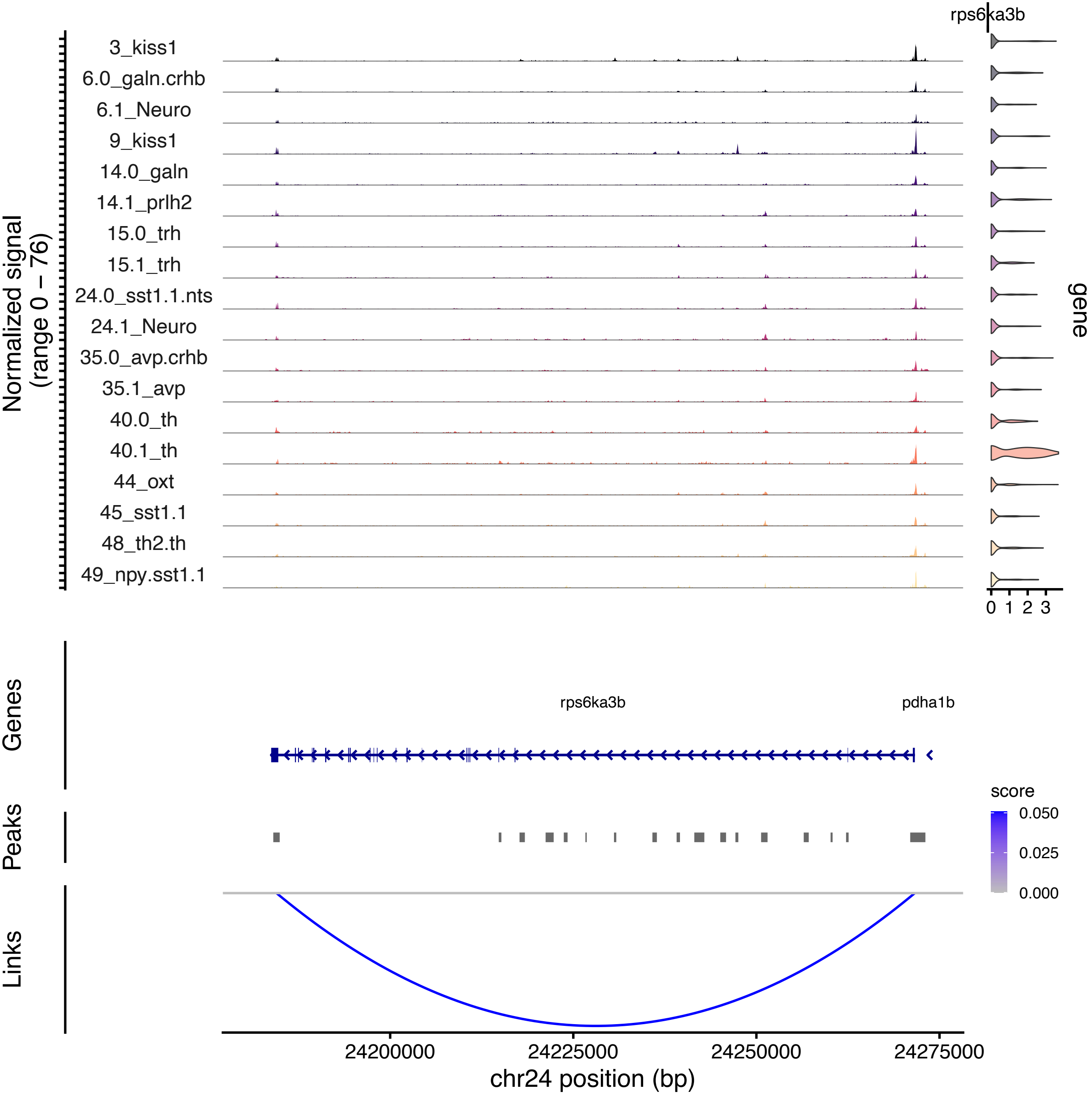

rps6ka3b
Normalized signal
(range 0 – 76)
3_kiss1
6.0_galn.crhb
6.1_Neuro
9_kiss1
14.0_galn
14.1_prlh2
15.0_trh
15.1_trh
24.0_sst1.1.nts
24.1_Neuro
35.0_avp.crhb
35.1_avp
40.0_th
40.1_th
44_oxt
45_sst1.1
48_th2.th
49_npy.sst1.1
gene
0 1 2 3
Genes
rps6ka3b
pdha1b
Peaks
score
0.050
0.025
0.000
Links
24200000
24225000
24250000
24275000
chr24 position (bp)

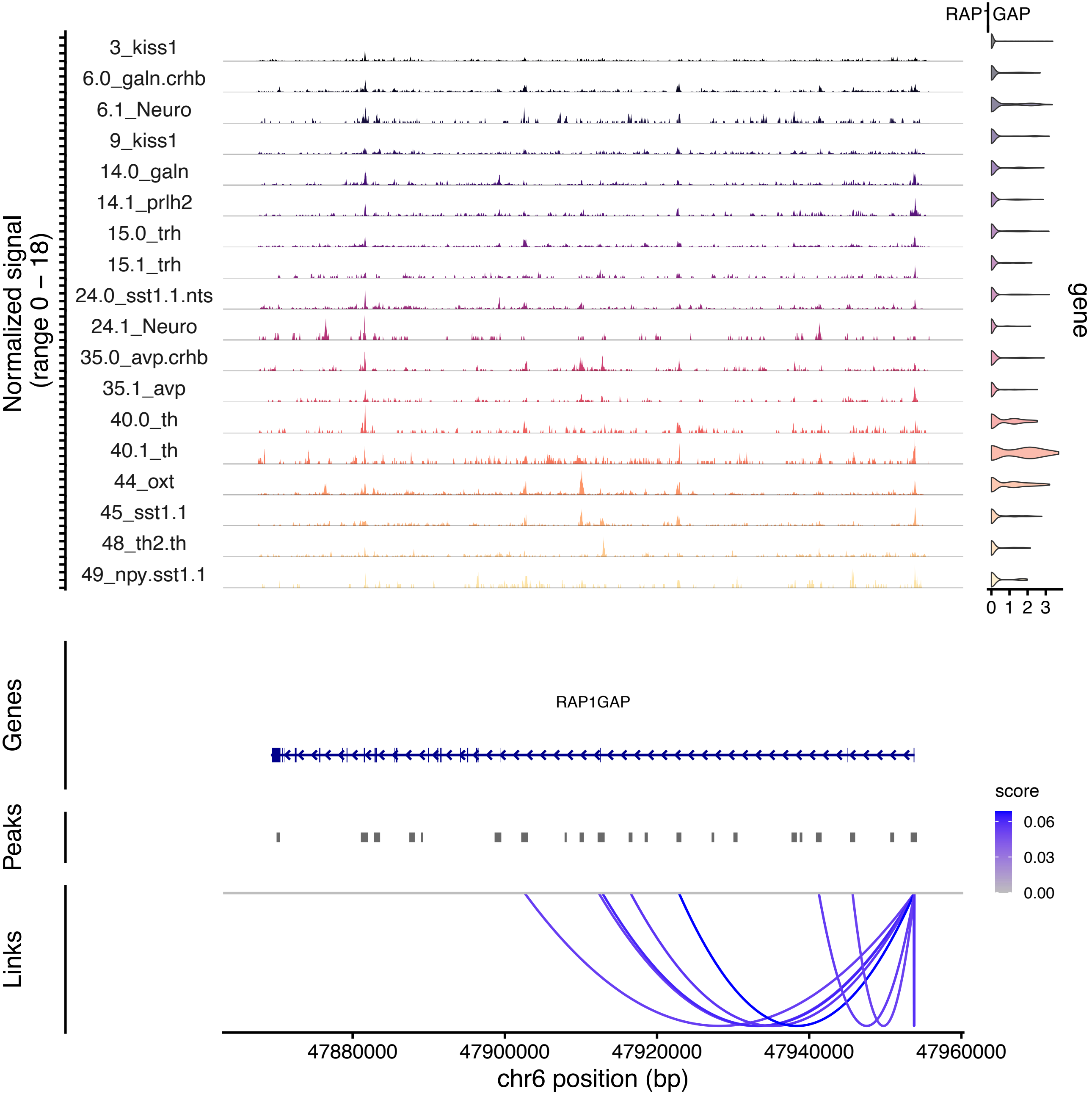

RAP1GAP
Normalized signal
(range 0 – 18)
3_kiss1
6.0_galn.crhb
6.1_Neuro
9_kiss1
14.0_galn
14.1_prlh2
15.0_trh
15.1_trh
24.0_sst1.1.nts
24.1_Neuro
35.0_avp.crhb
35.1_avp
40.0_th
40.1_th
44_oxt
45_sst1.1
48_th2.th
49_npy.sst1.1
gene
0 1 2 3
Genes
RAP1GAP
Peaks
score
0.06
0.03
0.00
Links
47880000
47900000
47920000
47940000
47960000
chr6 position (bp)

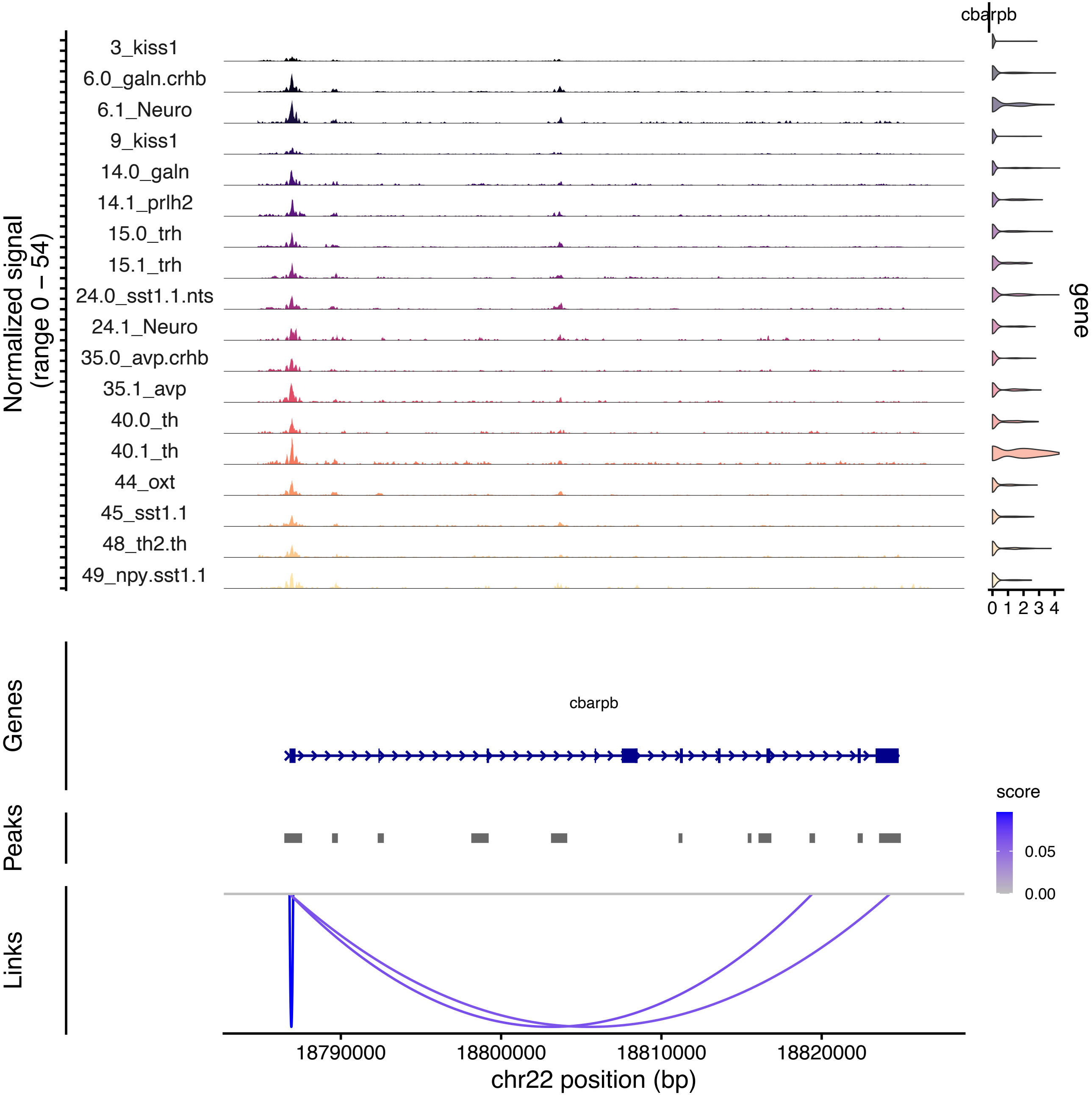

cbarpb
Normalized signal
(range 0 – 54)
3_kiss1
6.0_galn.crhb
6.1_Neuro
9_kiss1
14.0_galn
14.1_prlh2
15.0_trh
15.1_trh
24.0_sst1.1.nts
24.1_Neuro
35.0_avp.crhb
35.1_avp
40.0_th
40.1_th
44_oxt
45_sst1.1
48_th2.th
49_npy.sst1.1
gene
0 1 2 3 4
Genes
cbarpb
Peaks
score
0.05
0.00
Links
18790000
18800000
18810000
18820000
chr22 position (bp)

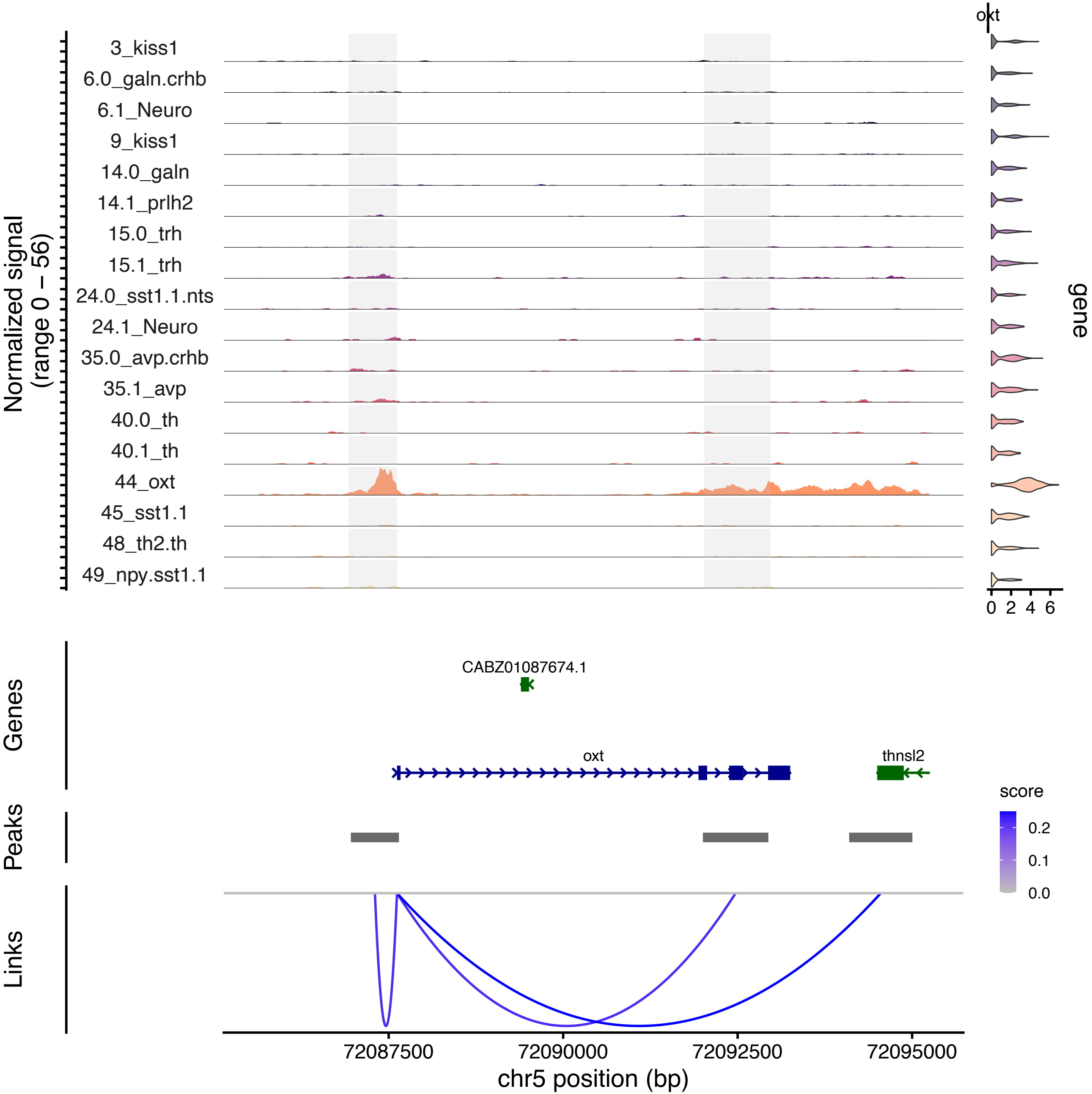

Normalized signal
(range 0 – 56)
3_kiss1
6.0_galn.crhb
6.1_Neuro
9_kiss1
14.0_galn
14.1_prlh2
15.0_trh
15.1_trh
24.0_sst1.1.nts
24.1_Neuro
35.0_avp.crhb
35.1_avp
40.0_th
40.1_th
44_oxt
45_sst1.1
48_th2.th
49_npy.sst1.1
oxt
gene
0 2 4 6
Genes
CABZ01087674.1
oxt
thnsl2
Peaks
score
0.2
0.1
0.0
Links
72087500 72090000 72092500 72095000
chr5 position (bp)

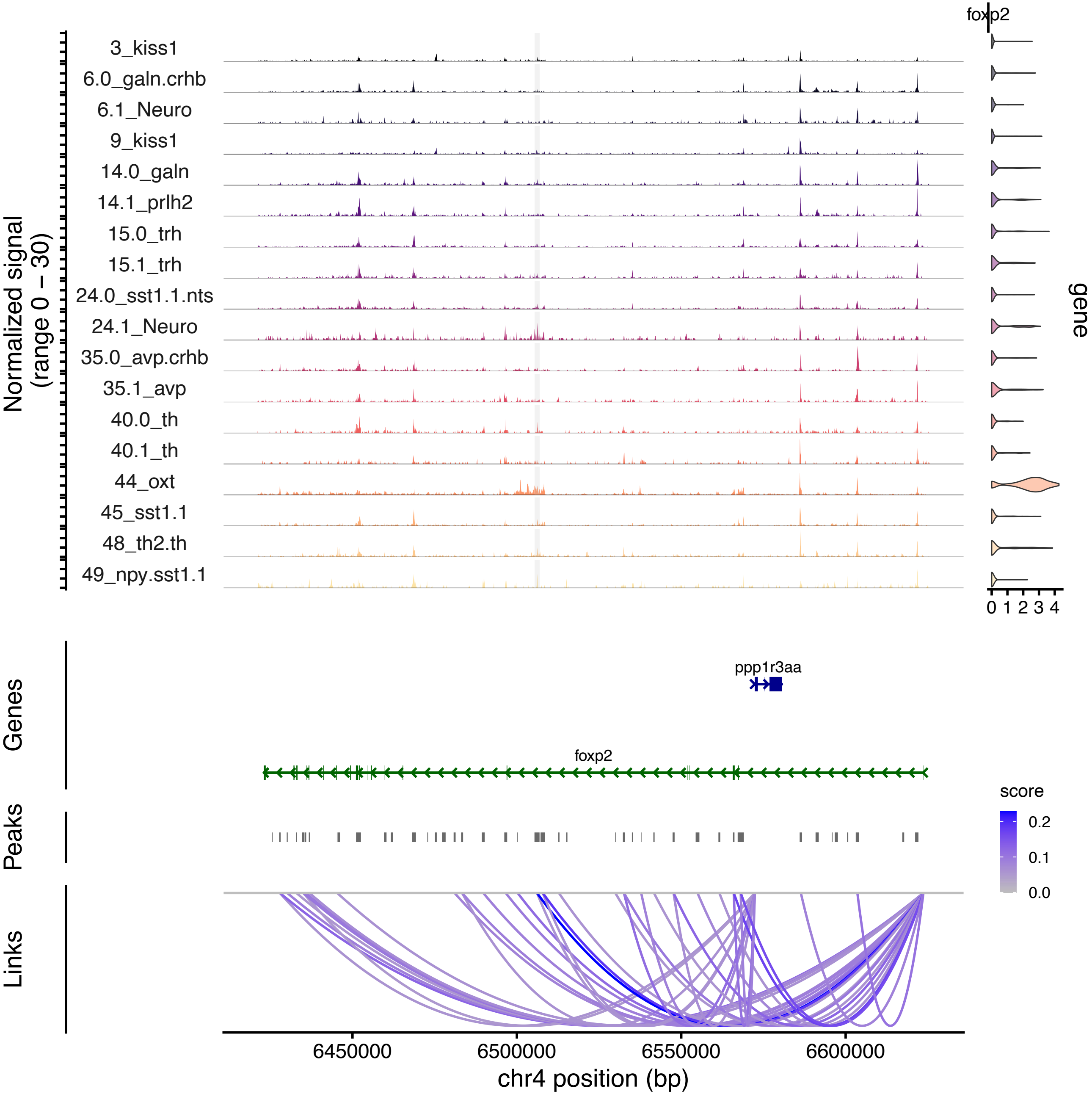

foxp2
Normalized signal
(range 0 – 30)
3_kiss1
6.0_galn.crhb
6.1_Neuro
9_kiss1
14.0_galn
14.1_prlh2
15.0_trh
15.1_trh
24.0_sst1.1.nts
24.1_Neuro
35.0_avp.crhb
35.1_avp
40.0_th
40.1_th
44_oxt
45_sst1.1
48_th2.th
49_npy.sst1.1
gene
0 1 2 3 4
Genes
ppp1r3aa
foxp2
Peaks
score
0.2
0.1
0.0
Links
6450000
6500000
6550000
6600000
chr4 position (bp)

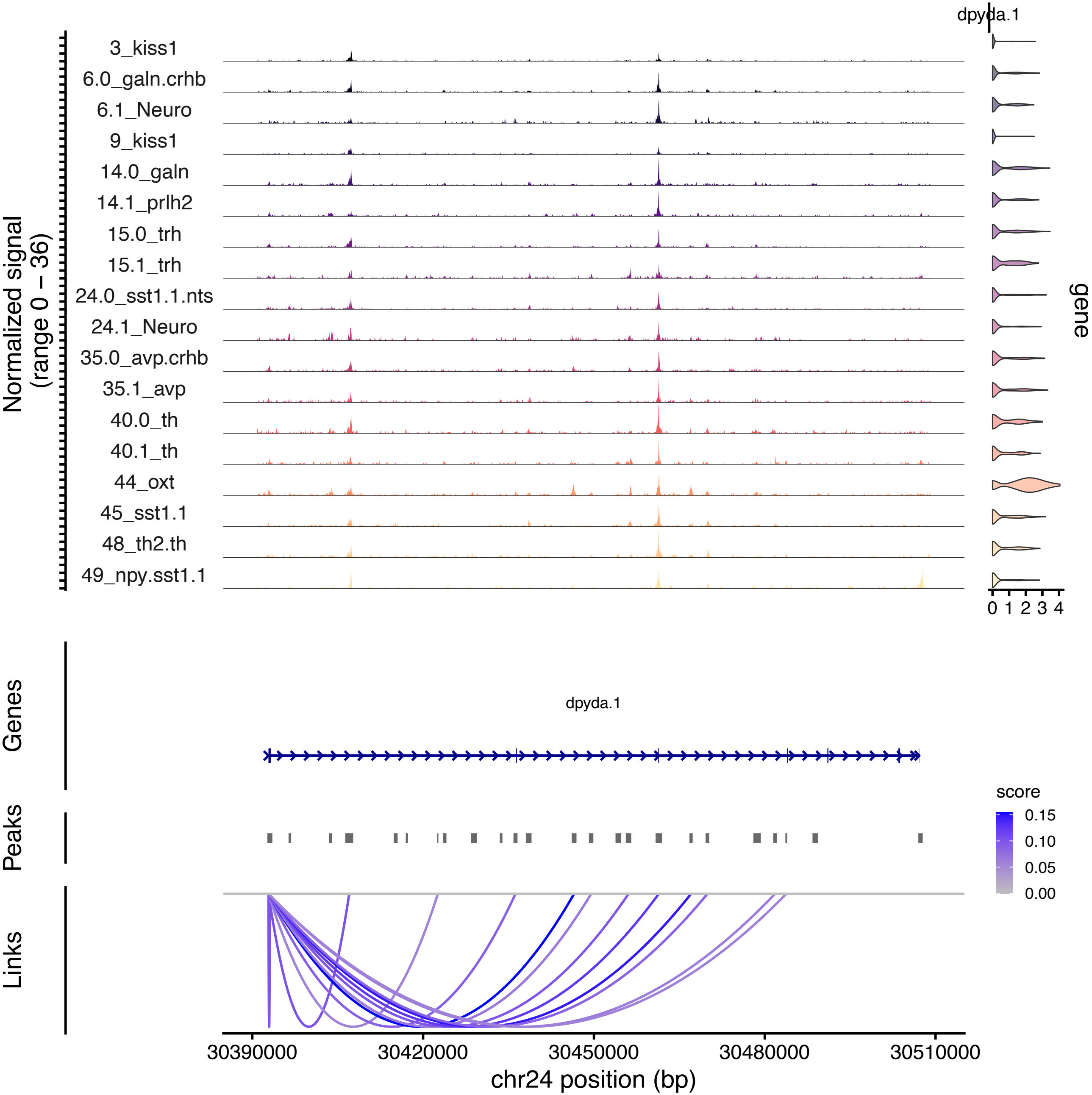

dpyda.1
Normalized signal
(range 0 – 36)
3_kiss1
6.0_galn.crhb
6.1_Neuro
9_kiss1
14.0_galn
14.1_prlh2
15.0_trh
15.1_trh
24.0_sst1.1.nts
24.1_Neuro
35.0_avp.crhb
35.1_avp
40.0_th
40.1_th
44_oxt
45_sst1.1
48_th2.th
49_npy.sst1.1
gene
0 1 2 3 4
Genes
dpyda.1
Peaks
score
0.15
0.10
0.05
0.00
Links
30390000 30420000 30450000 30480000 30510000
chr24 position (bp)

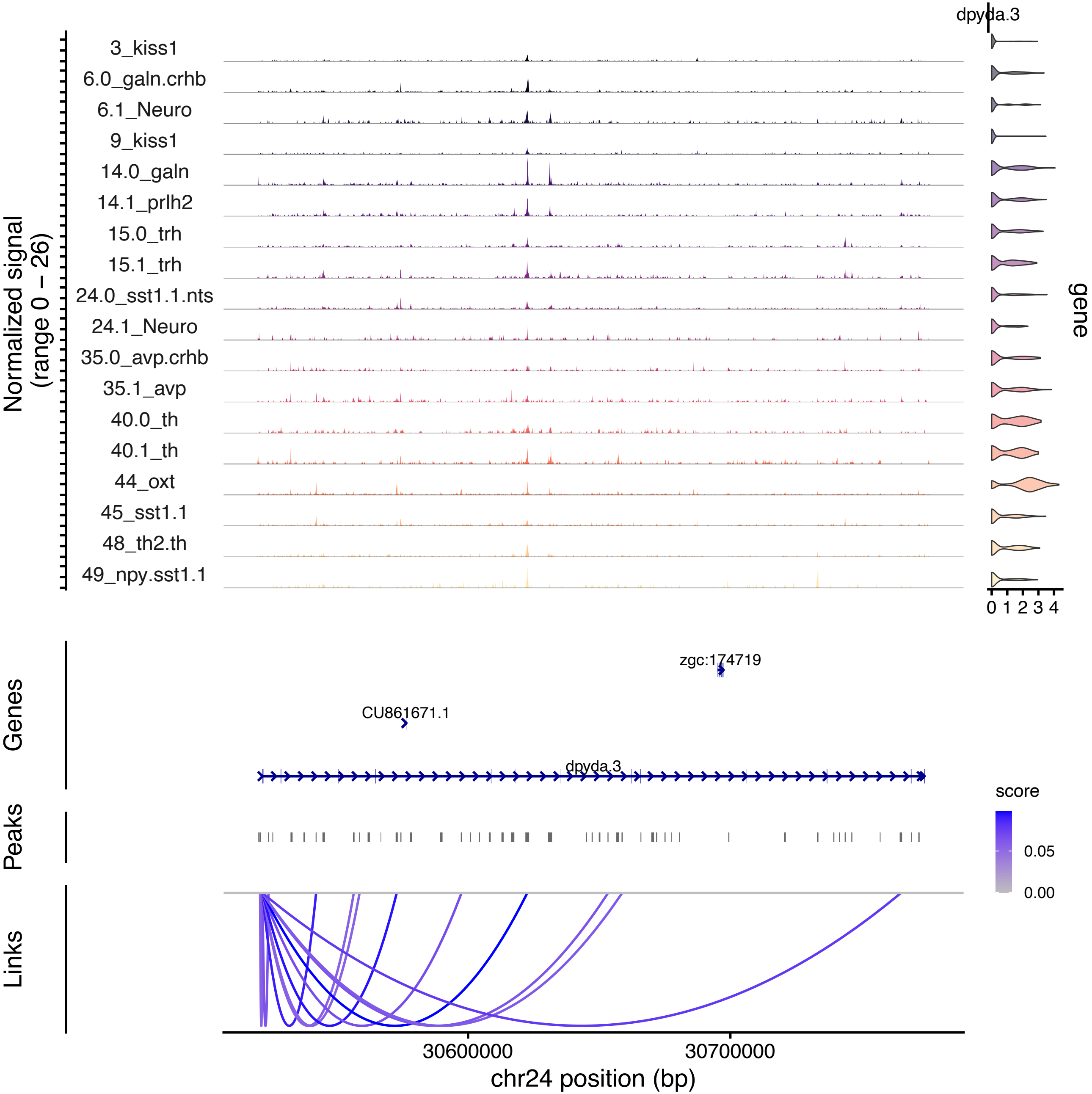

dpyda.3
Normalized signal
(range 0 – 26)
3_kiss1
6.0_galn.crhb
6.1_Neuro
9_kiss1
14.0_galn
14.1_prlh2
15.0_trh
15.1_trh
24.0_sst1.1.nts
24.1_Neuro
35.0_avp.crhb
35.1_avp
40.0_th
40.1_th
44_oxt
45_sst1.1
48_th2.th
49_npy.sst1.1
gene
0 1 2 3 4
Genes
zgc:174719
CU861671.1
dpyda.3
Peaks
Links
score
0.05
0.00
30600000
30700000
chr24 position (bp)

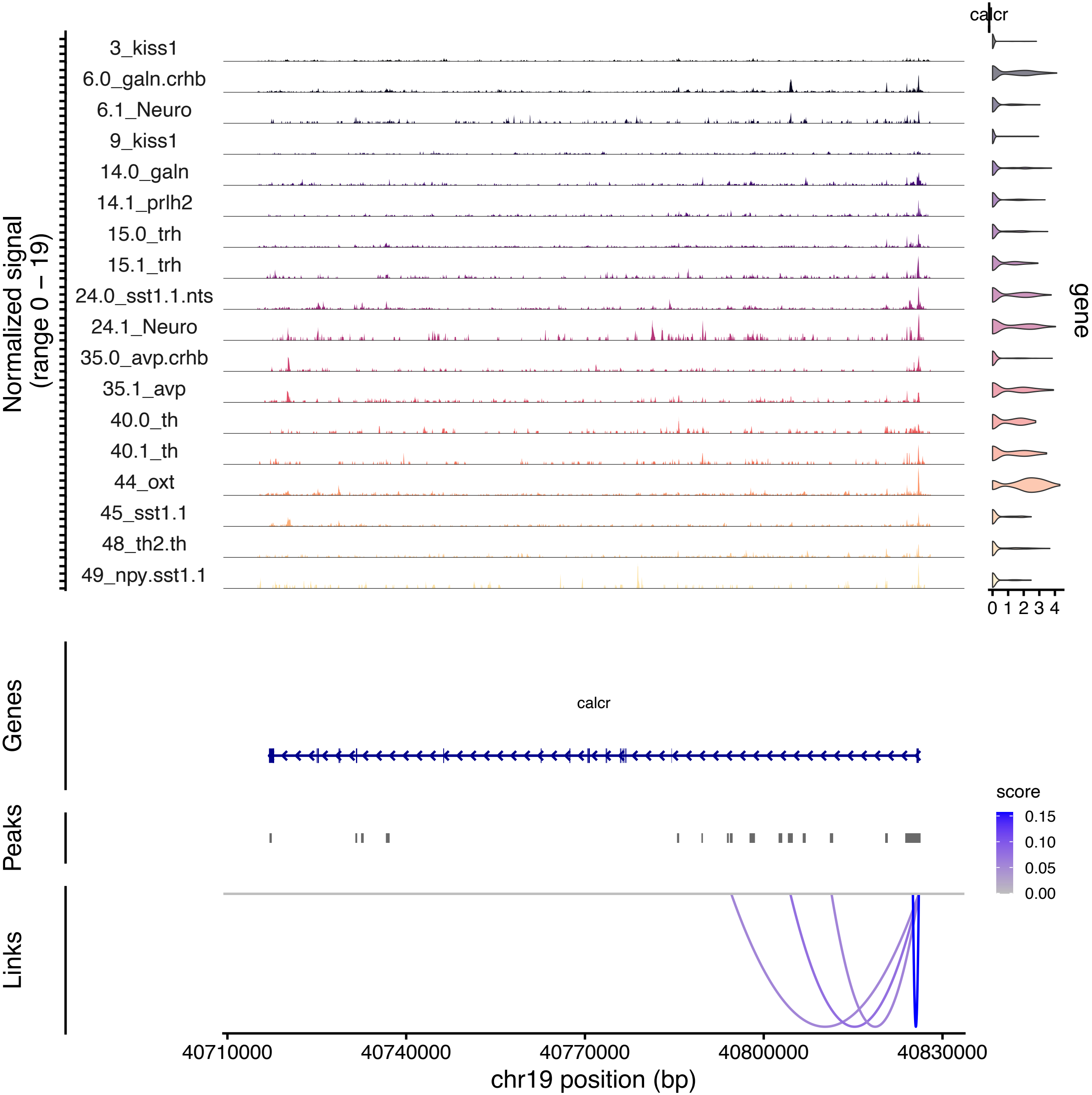

calcr
Normalized signal
(range 0 – 19)
3_kiss1
6.0_galn.crhb
6.1_Neuro
9_kiss1
14.0_galn
14.1_prlh2
15.0_trh
15.1_trh
24.0_sst1.1.nts
24.1_Neuro
35.0_avp.crhb
35.1_avp
40.0_th
40.1_th
44_oxt
45_sst1.1
48_th2.th
49_npy.sst1.1
gene
0 1 2 3 4
Genes
calcr
Peaks
Links
score
0.15
0.10
0.05
0.00
40710000 40740000 40770000 40800000 40830000
chr19 position (bp)

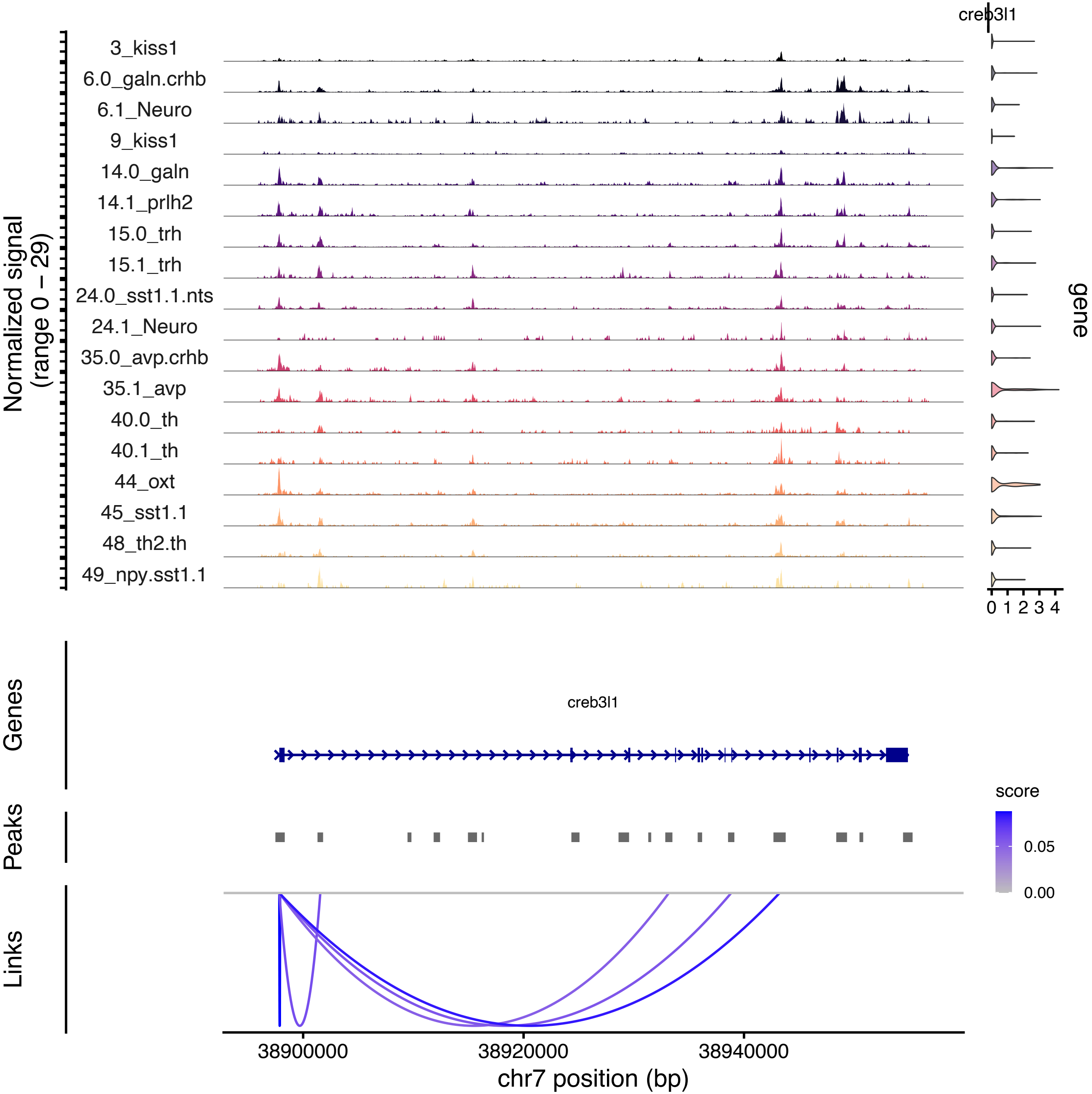

creb3l1
Normalized signal
(range 0 – 29)
3_kiss1
6.0_galn.crhb
6.1_Neuro
9_kiss1
14.0_galn
14.1_prlh2
15.0_trh
15.1_trh
24.0_sst1.1.nts
24.1_Neuro
35.0_avp.crhb
35.1_avp
40.0_th
40.1_th
44_oxt
45_sst1.1
48_th2.th
49_npy.sst1.1
gene
0 1 2 3 4
Genes
creb3l1
Peaks
score
0.05
0.00
Links
38900000
38920000
38940000
chr7 position (bp)

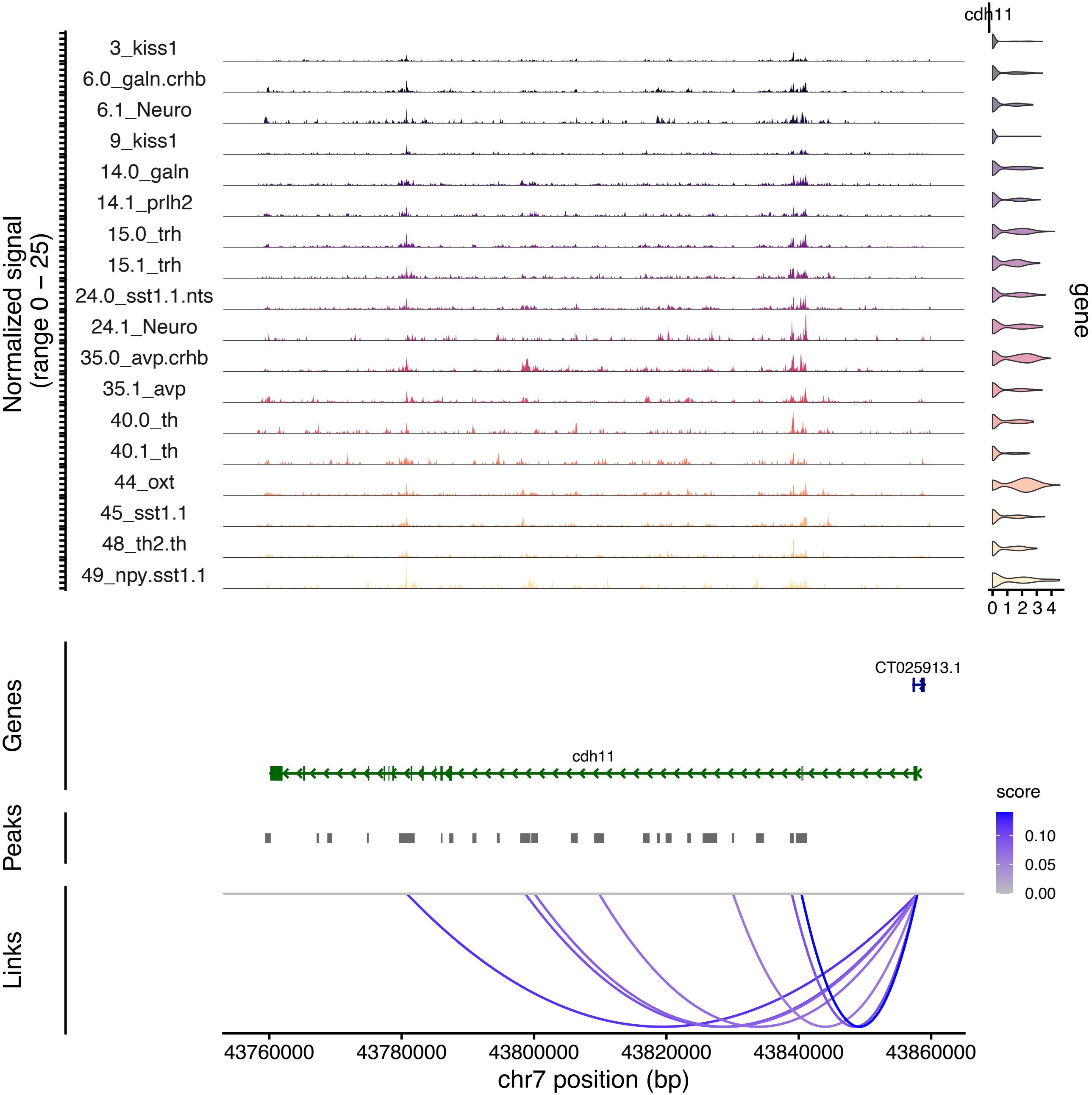

cdh11
Normalized signal
(range 0 – 25)
3_kiss1
6.0_galn.crhb
6.1_Neuro
9_kiss1
14.0_galn
14.1_prlh2
15.0_trh
15.1_trh
24.0_sst1.1.nts
24.1_Neuro
35.0_avp.crhb
35.1_avp
40.0_th
40.1_th
44_oxt
45_sst1.1
48_th2.th
49_npy.sst1.1
gene
0 1 2 3 4
Genes
CT025913.1
cdh11
Peaks
score
0.10
0.05
0.00
Links
43760000 43780000 43800000 43820000 43840000 43860000
chr7 position (bp)

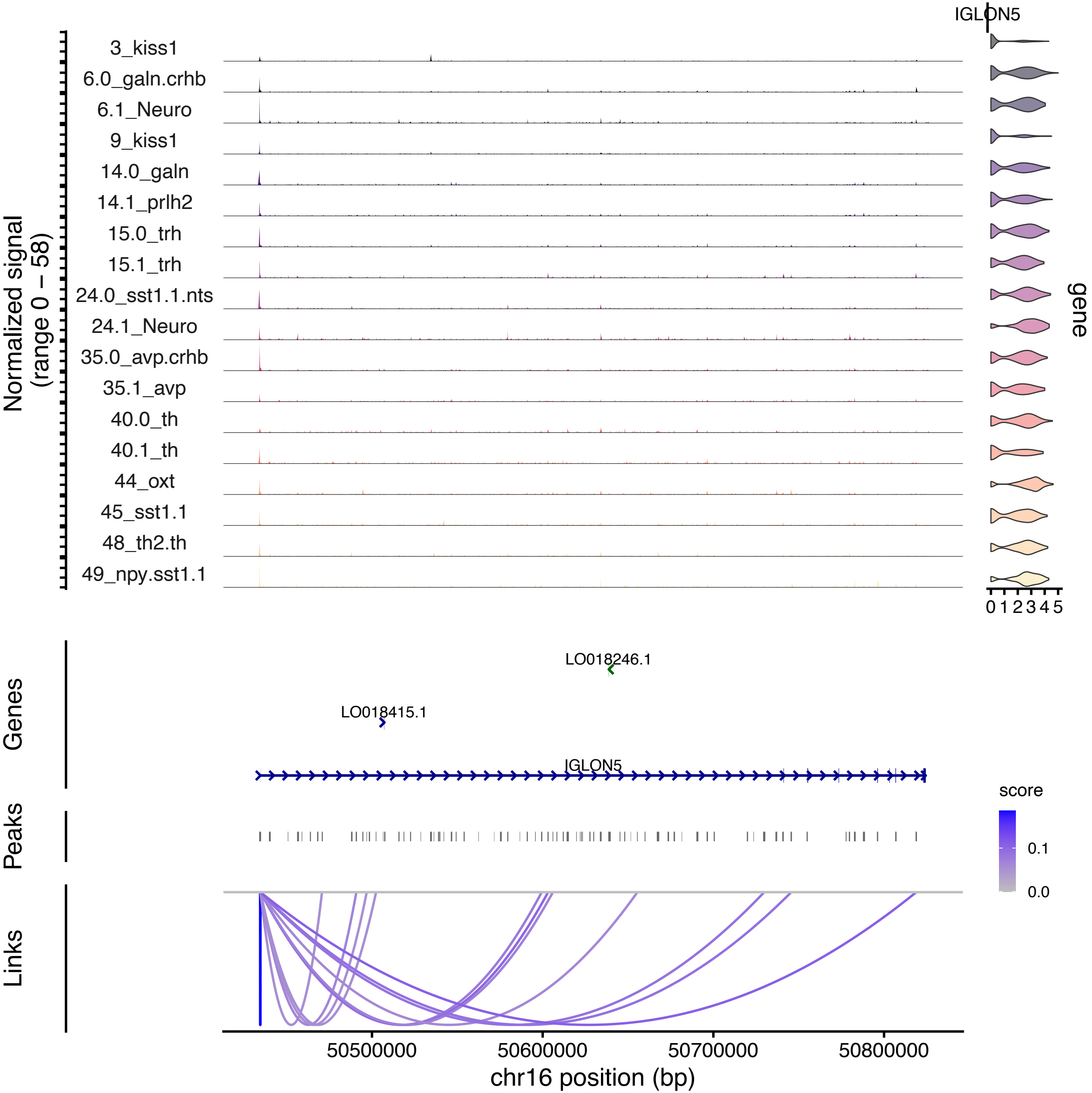

IGLON5
Normalized signal
(range 0 – 58)
3_kiss1
6.0_galn.crhb
6.1_Neuro
9_kiss1
14.0_galn
14.1_prlh2
15.0_trh
15.1_trh
24.0_sst1.1.nts
24.1_Neuro
35.0_avp.crhb
35.1_avp
40.0_th
40.1_th
44_oxt
45_sst1.1
48_th2.th
49_npy.sst1.1
gene
0 1 2 3 4 5
Genes
LO018246.1
LO018415.1
IGLON5
Peaks
score
0.1
0.0
Links
50500000 50600000 50700000 50800000
chr16 position (bp)

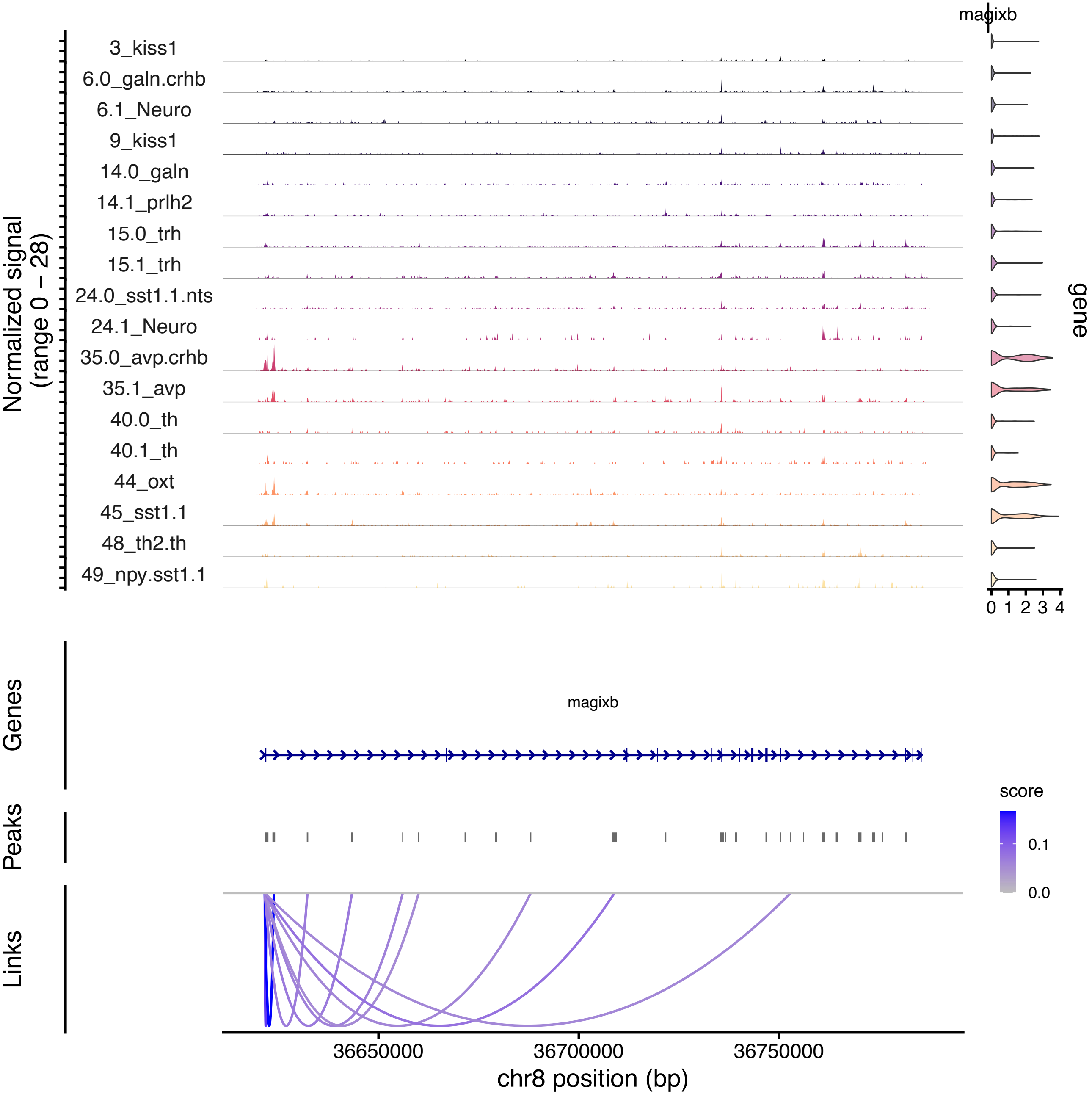

magixb
Normalized signal
(range 0 – 28)
3_kiss1
6.0_galn.crhb
6.1_Neuro
9_kiss1
14.0_galn
14.1_prlh2
15.0_trh
15.1_trh
24.0_sst1.1.nts
24.1_Neuro
35.0_avp.crhb
35.1_avp
40.0_th
40.1_th
44_oxt
45_sst1.1
48_th2.th
49_npy.sst1.1
0 1 2 3 4
gene
Genes
magixb
Peaks
score
0.1
0.0
Links
36650000
36700000
36750000
chr8 position (bp)

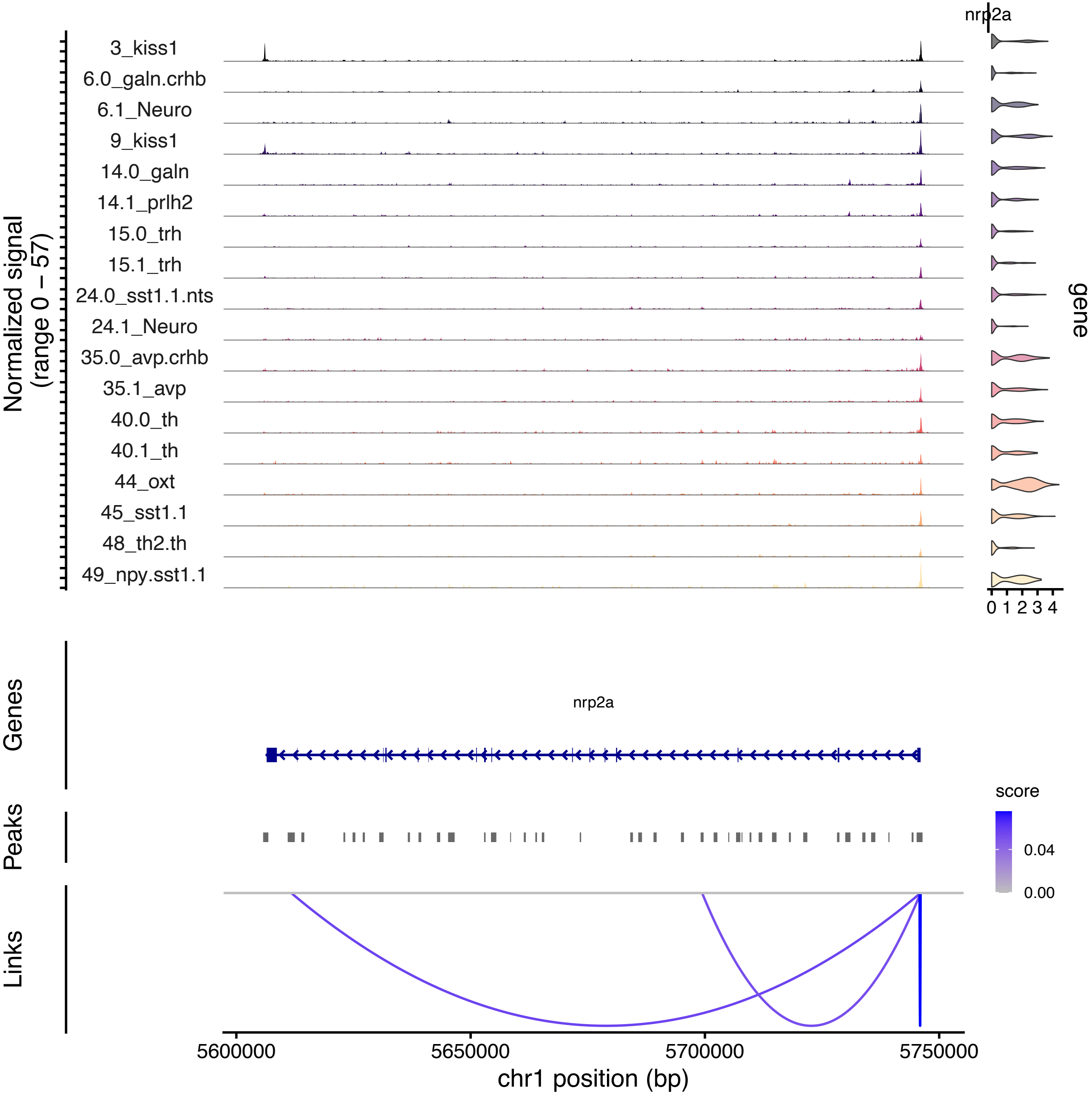

nrp2a
Normalized signal
(range 0 – 57)
3_kiss1
6.0_galn.crhb
6.1_Neuro
9_kiss1
14.0_galn
14.1_prlh2
15.0_trh
15.1_trh
24.0_sst1.1.nts
24.1_Neuro
35.0_avp.crhb
35.1_avp
40.0_th
40.1_th
44_oxt
45_sst1.1
48_th2.th
49_npy.sst1.1
gene
0 1 2 3 4
Genes
nrp2a
Peaks
score
0.04
0.00
Links
5600000 5650000 5700000 5750000
chr1 position (bp)

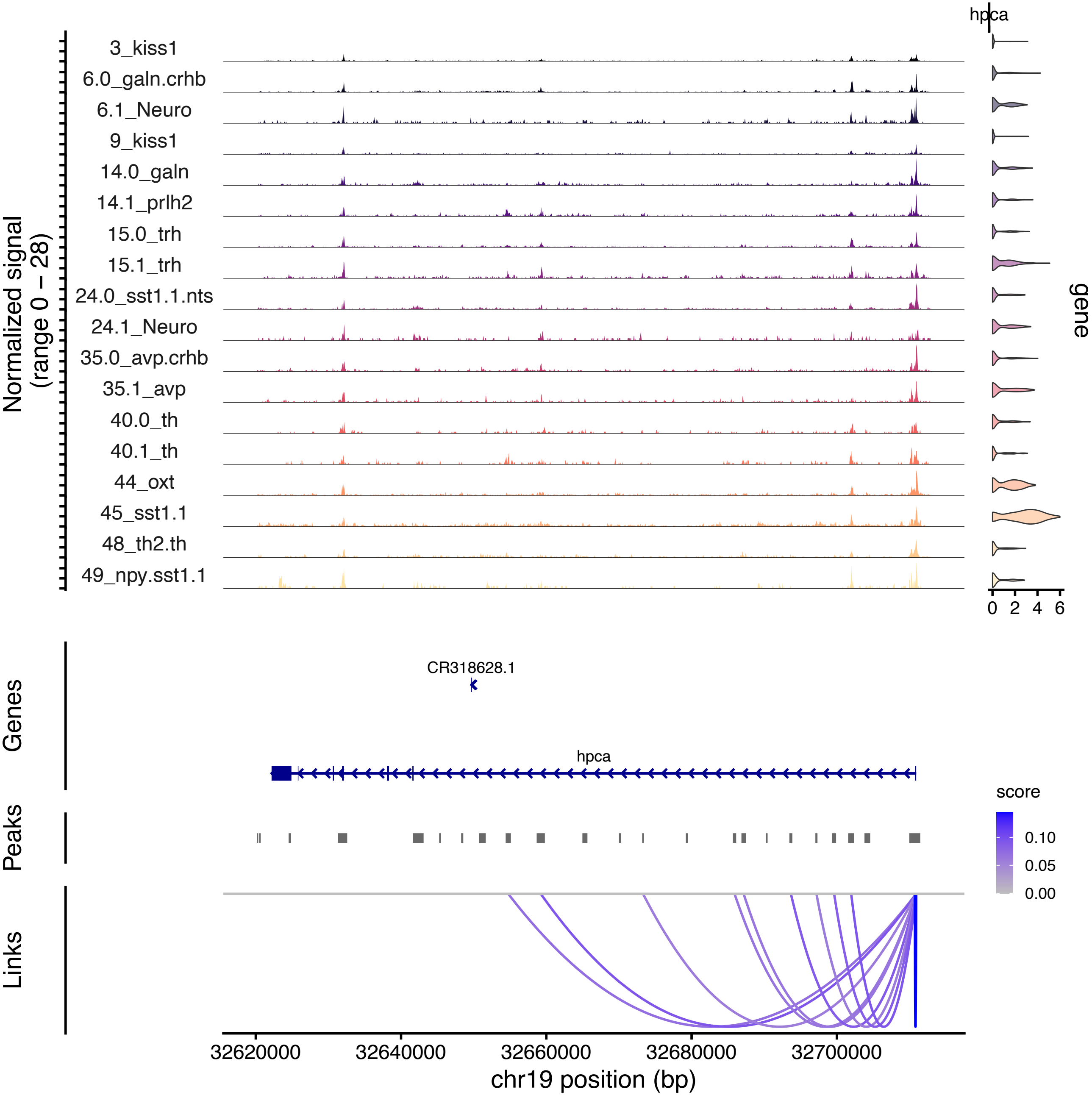

hpca
Normalized signal
(range 0 – 28)
3_kiss1
6.0_galn.crhb
6.1_Neuro
9_kiss1
14.0_galn
14.1_prlh2
15.0_trh
15.1_trh
24.0_sst1.1.nts
24.1_Neuro
35.0_avp.crhb
35.1_avp
40.0_th
40.1_th
44_oxt
45_sst1.1
48_th2.th
49_npy.sst1.1
gene
0 2 4 6
Genes
CR318628.1
hpca
Peaks
score
0.10
0.05
0.00
Links
32620000 32640000 32660000 32680000 32700000
chr19 position (bp)

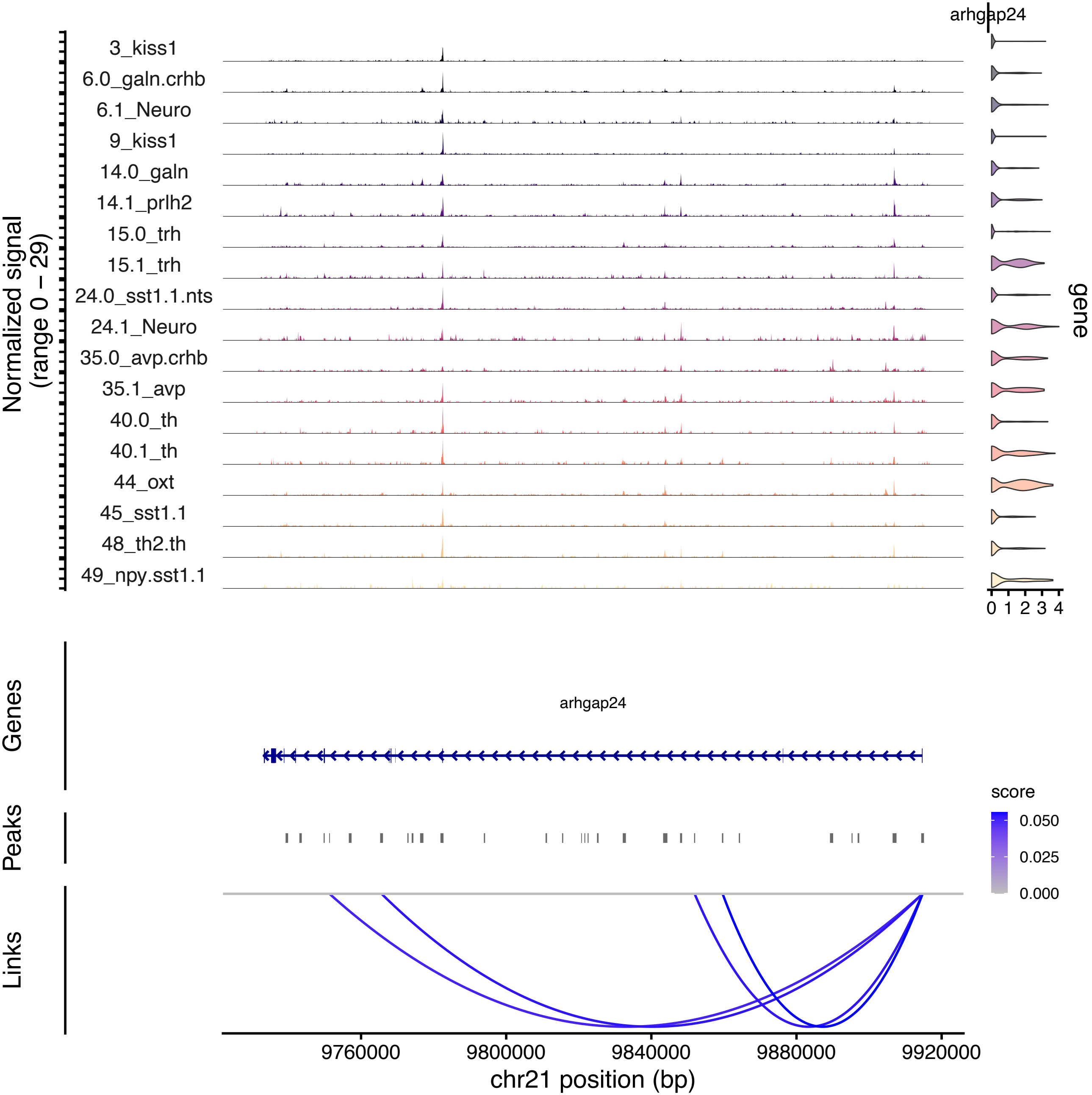

arhgap24
Normalized signal
(range 0 – 29)
3_kiss1
6.0_galn.crhb
6.1_Neuro
9_kiss1
14.0_galn
14.1_prlh2
15.0_trh
15.1_trh
24.0_sst1.1.nts
24.1_Neuro
35.0_avp.crhb
35.1_avp
40.0_th
40.1_th
44_oxt
45_sst1.1
48_th2.th
49_npy.sst1.1
gene
0 1 2 3 4
Genes
arhgap24
Peaks
Links
score
0.050
0.025
0.000
9760000 9800000 9840000 9880000 9920000
chr21 position (bp)

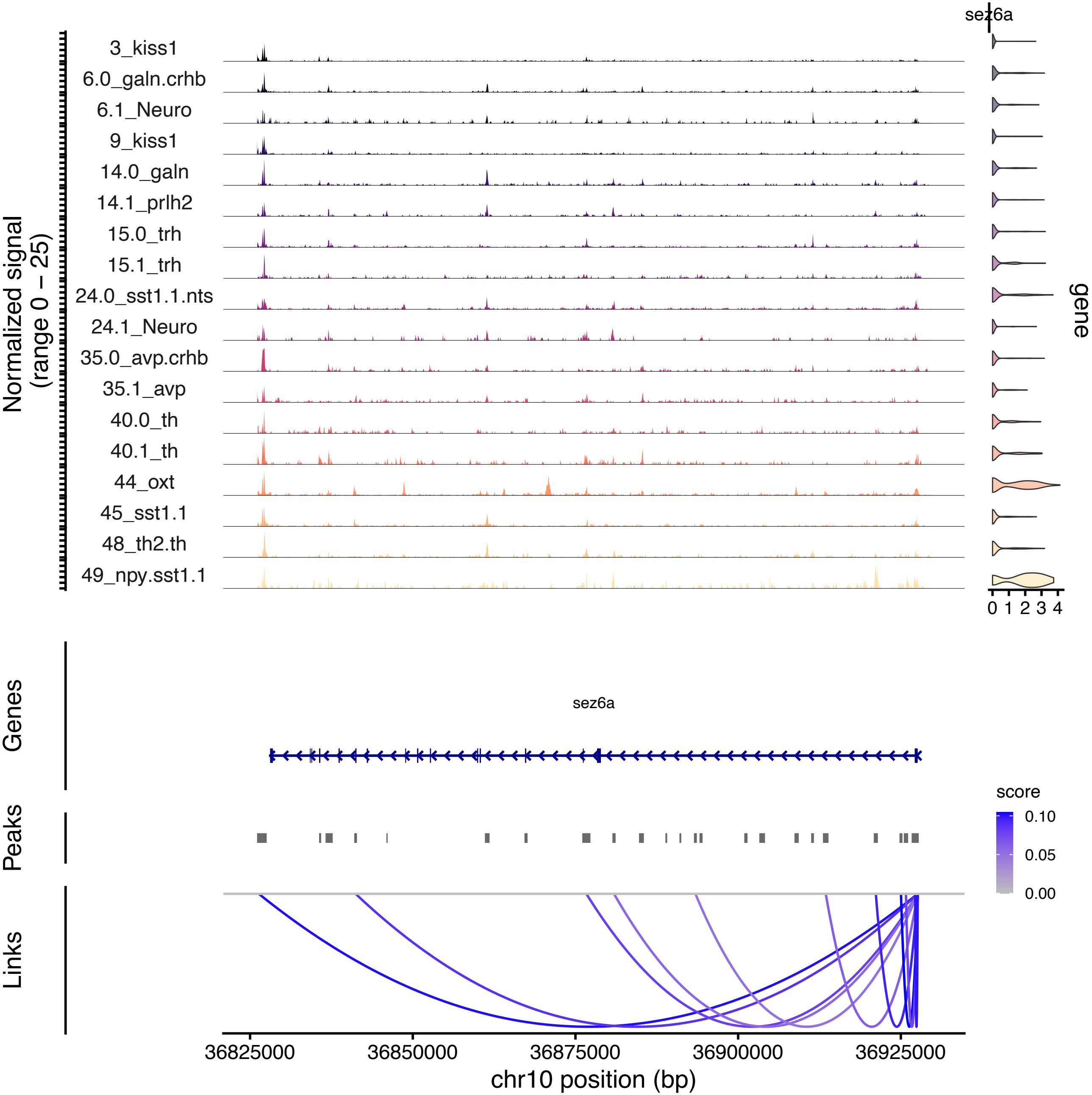

Normalized signal
(range 0 – 25)
3_kiss1
6.0_galn.crhb
6.1_Neuro
9_kiss1
14.0_galn
14.1_prlh2
15.0_trh
15.1_trh
24.0_sst1.1.nts
24.1_Neuro
35.0_avp.crhb
35.1_avp
40.0_th
40.1_th
44_oxt
45_sst1.1
48_th2.th
49_npy.sst1.1
sez6a
gene
0 1 2 3 4
Genes
sez6a
Peaks
score
0.10
0.05
0.00
Links
36825000
36850000
36875000
36900000
36925000
chr10 position (bp)

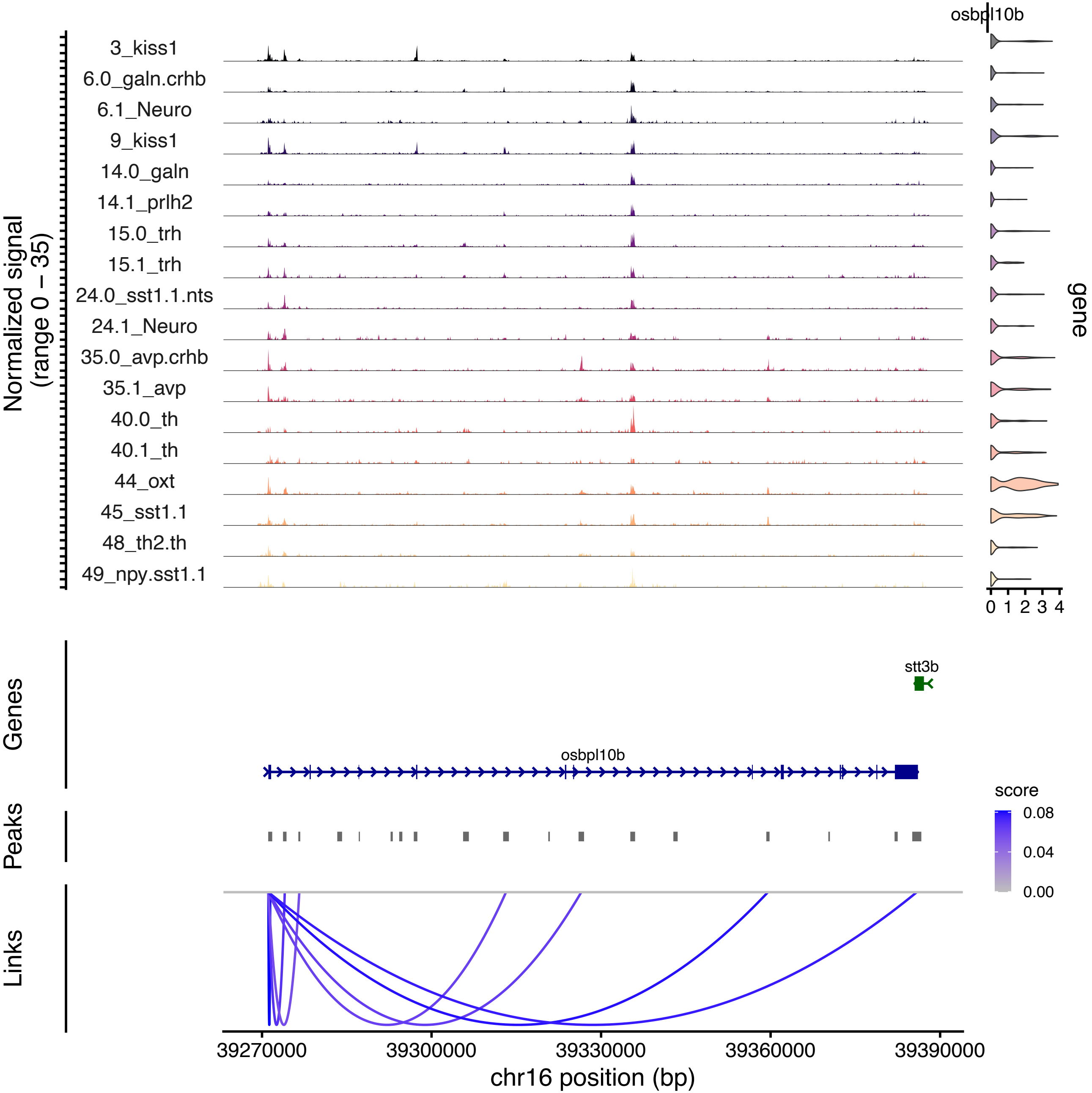

osbpl10b
Normalized signal
(range 0 – 35)
3_kiss1
6.0_galn.crhb
6.1_Neuro
9_kiss1
14.0_galn
14.1_prlh2
15.0_trh
15.1_trh
24.0_sst1.1.nts
24.1_Neuro
35.0_avp.crhb
35.1_avp
40.0_th
40.1_th
44_oxt
45_sst1.1
48_th2.th
49_npy.sst1.1
gene
0 1 2 3 4
Genes
stt3b
osbpl10b
Peaks
score
0.08
0.04
0.00
Links
39270000 39300000 39330000 39360000 39390000
chr16 position (bp)

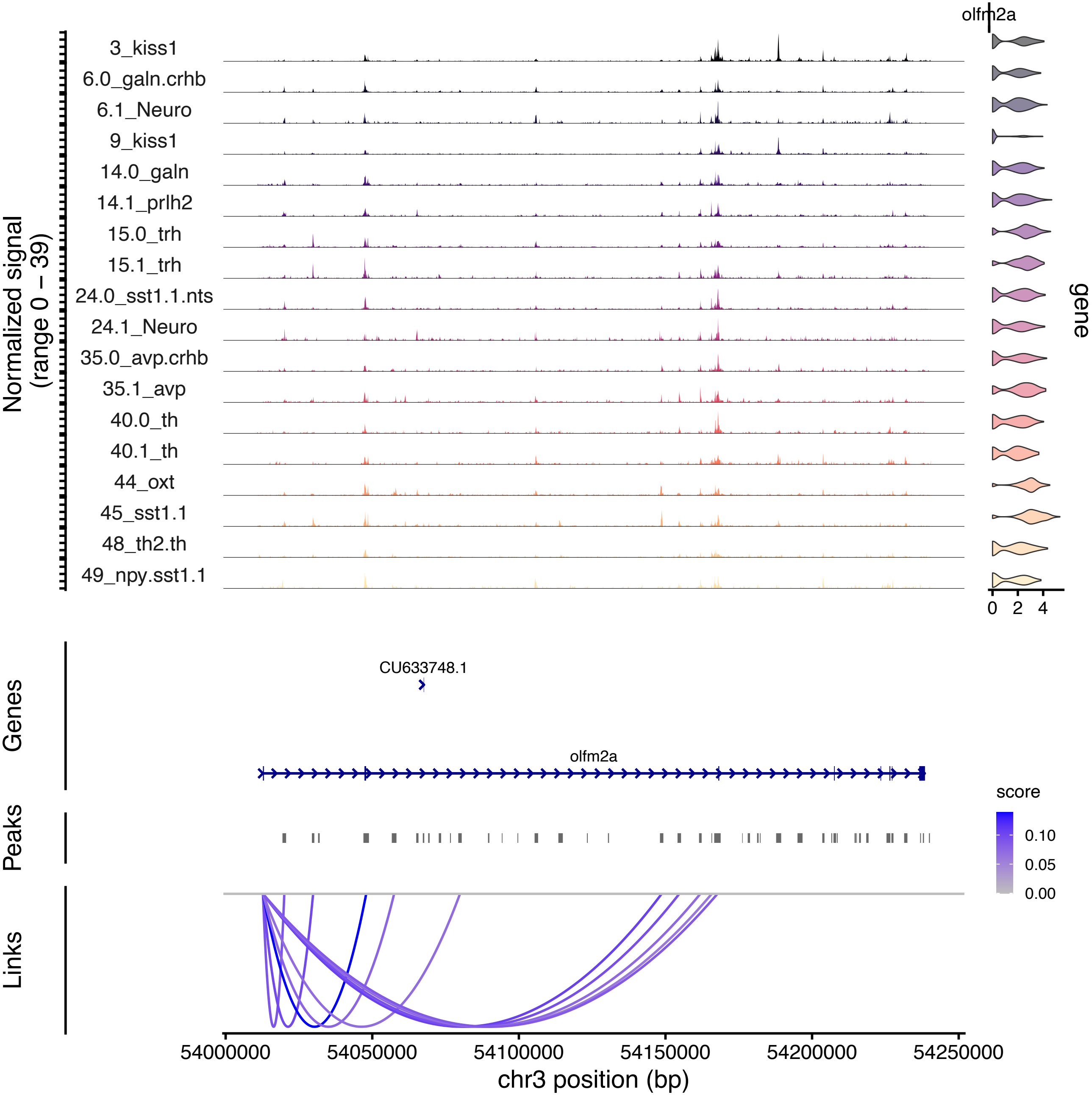

olfm2a
Normalized signal
(range 0 – 39)
3_kiss1
6.0_galn.crhb
6.1_Neuro
9_kiss1
14.0_galn
14.1_prlh2
15.0_trh
15.1_trh
24.0_sst1.1.nts
24.1_Neuro
35.0_avp.crhb
35.1_avp
40.0_th
40.1_th
44_oxt
45_sst1.1
48_th2.th
49_npy.sst1.1
gene
0 2 4
Genes
CU633748.1
olfm2a
Peaks
score
0.10
0.05
0.00
Links
54000000 54050000 54100000 54150000 54200000 54250000
chr3 position (bp)

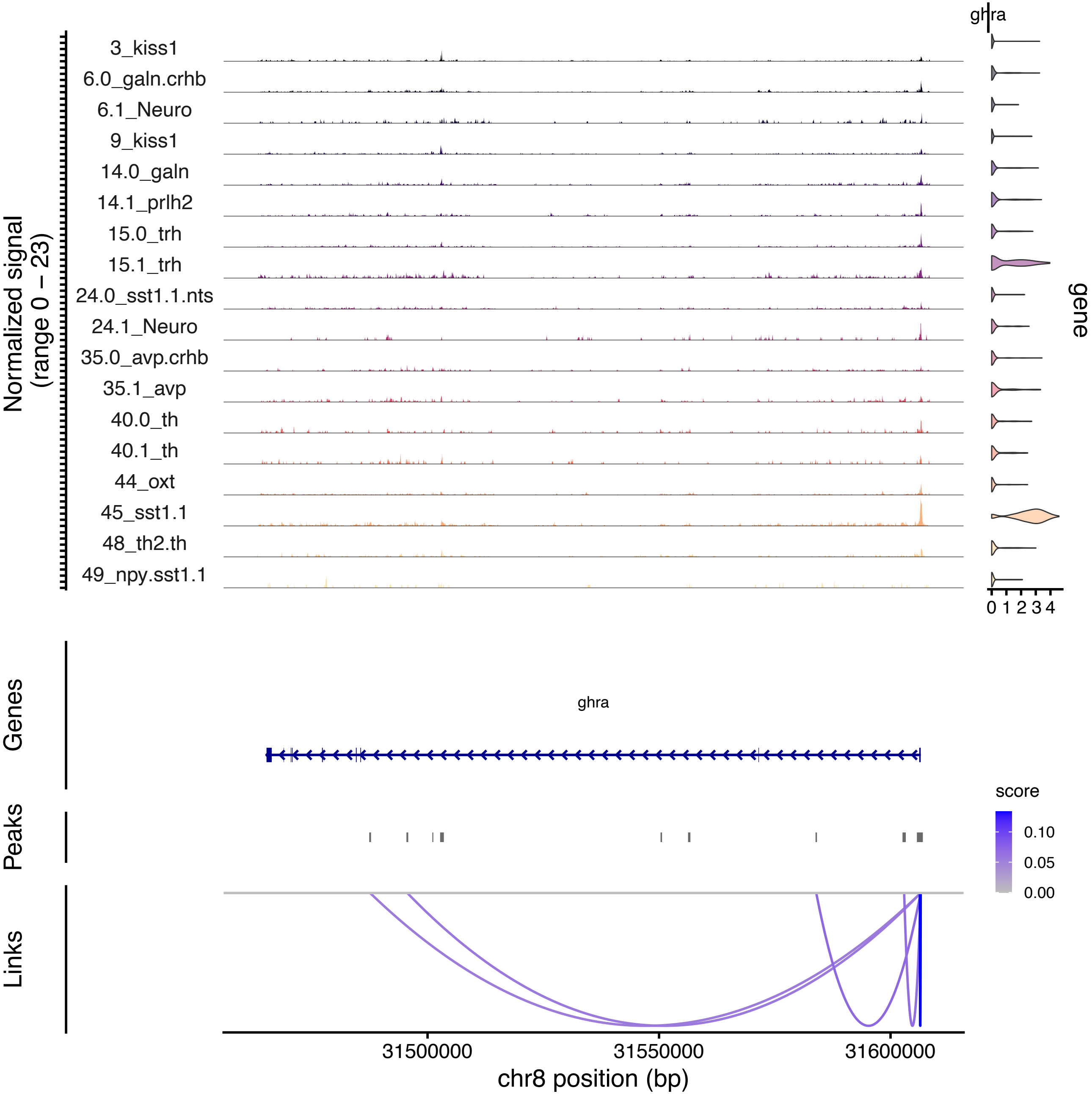

Normalized signal
(range 0 – 23)
3_kiss1
6.0_galn.crhb
6.1_Neuro
9_kiss1
14.0_galn
14.1_prlh2
15.0_trh
15.1_trh
24.0_sst1.1.nts
24.1_Neuro
35.0_avp.crhb
35.1_avp
40.0_th
40.1_th
44_oxt
45_sst1.1
48_th2.th
49_npy.sst1.1
ghra
gene
0 1 2 3 4
Genes
ghra
Peaks
Links
score
0.10
0.05
0.00
31500000
31550000
31600000
chr8 position (bp)

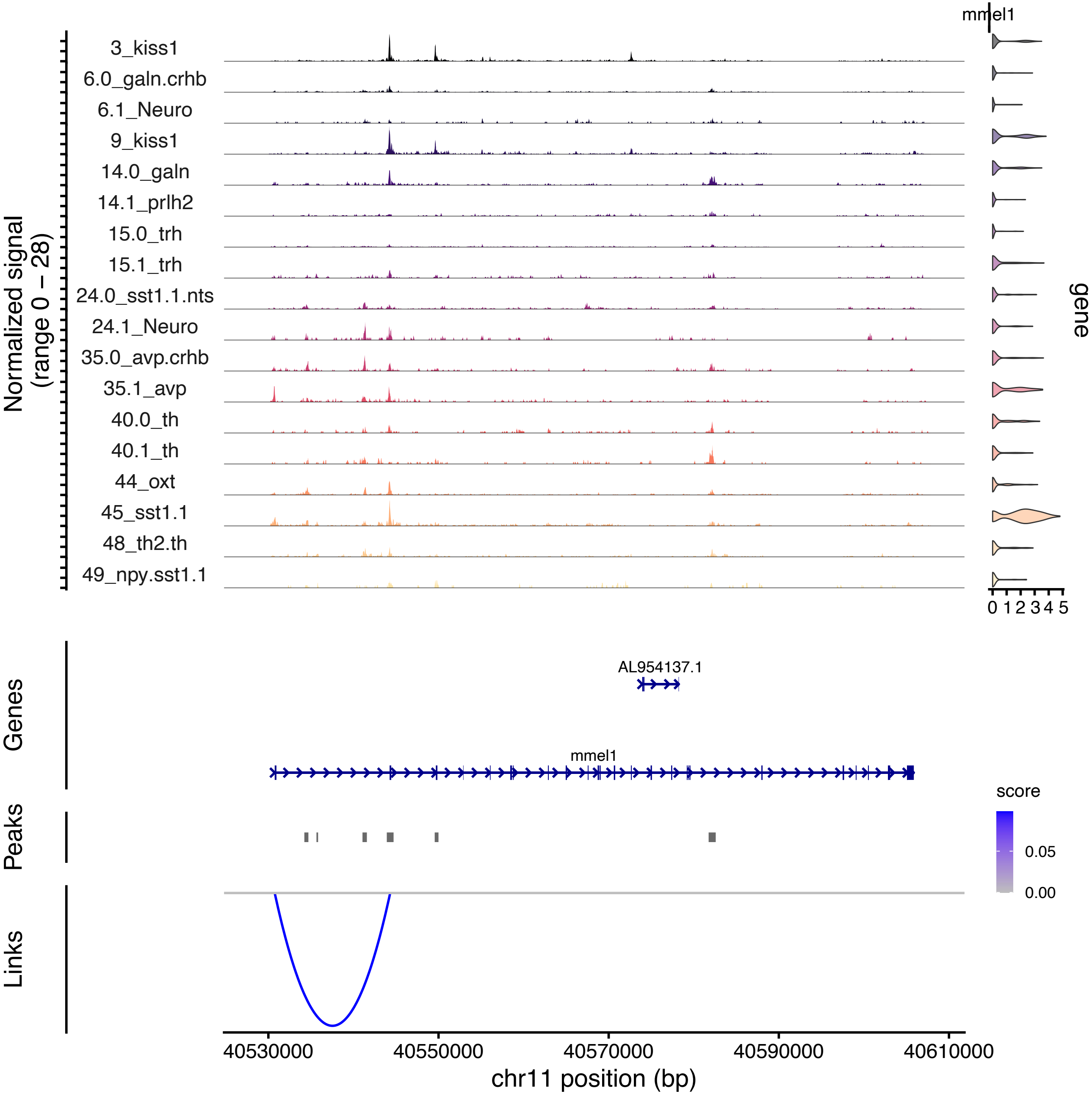

mmel1
Normalized signal
(range 0 – 28)
3_kiss1
6.0_galn.crhb
6.1_Neuro
9_kiss1
14.0_galn
14.1_prlh2
15.0_trh
15.1_trh
24.0_sst1.1.nts
24.1_Neuro
35.0_avp.crhb
35.1_avp
40.0_th
40.1_th
44_oxt
45_sst1.1
48_th2.th
49_npy.sst1.1
gene
0 1 2 3 4 5
Genes
AL954137.1
mmel1
Peaks
score
0.05
0.00
Links
40530000 40550000 40570000 40590000 40610000
chr11 position (bp)

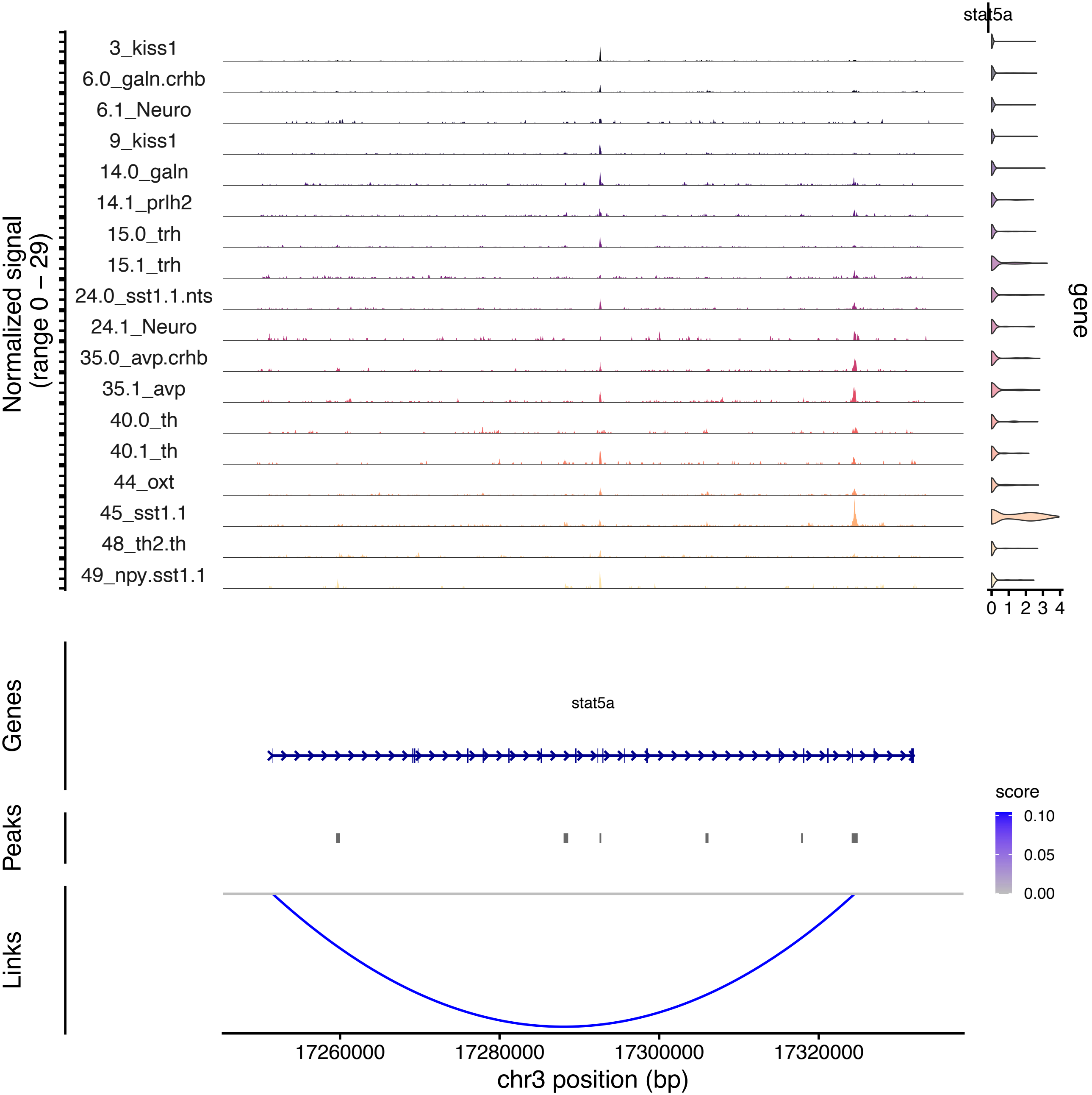

stat5a
Normalized signal
(range 0 – 29)
3_kiss1
6.0_galn.crhb
6.1_Neuro
9_kiss1
14.0_galn
14.1_prlh2
15.0_trh
15.1_trh
24.0_sst1.1.nts
24.1_Neuro
35.0_avp.crhb
35.1_avp
40.0_th
40.1_th
44_oxt
45_sst1.1
48_th2.th
49_npy.sst1.1
gene
0 1 2 3 4
Genes
stat5a
Peaks
score
0.10
0.05
0.00
Links
17260000 17280000 17300000 17320000
chr3 position (bp)

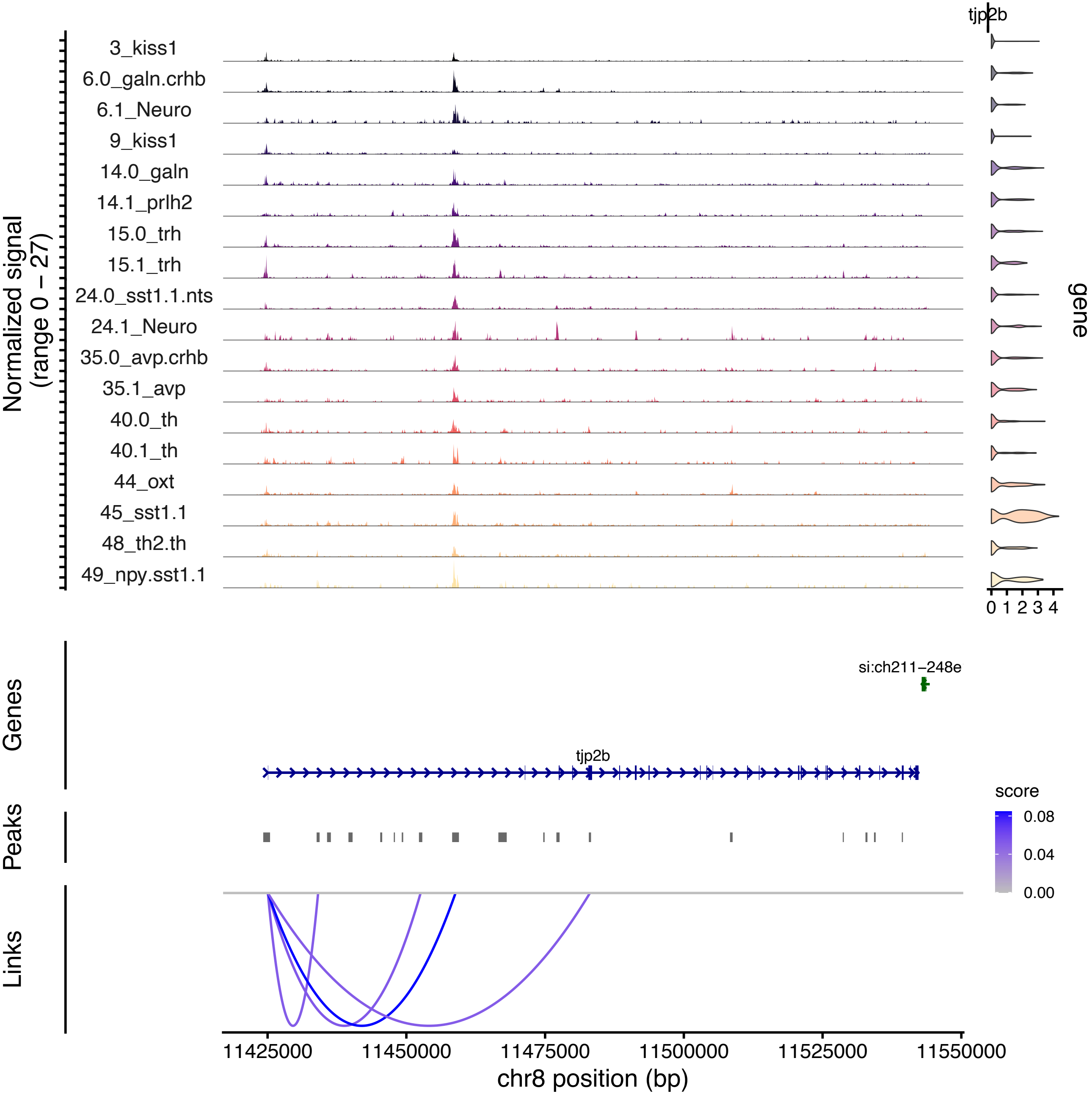

tjp2b
Normalized signal
(range 0 – 27)
3_kiss1
6.0_galn.crhb
6.1_Neuro
9_kiss1
14.0_galn
14.1_prlh2
15.0_trh
15.1_trh
24.0_sst1.1.nts
24.1_Neuro
35.0_avp.crhb
35.1_avp
40.0_th
40.1_th
44_oxt
45_sst1.1
48_th2.th
49_npy.sst1.1
gene
0 1 2 3 4
Genes
si:ch211–248e
tjp2b
Peaks
score
0.08
0.04
0.00
Links
11425000 11450000 11475000 11500000 11525000 11550000
chr8 position (bp)

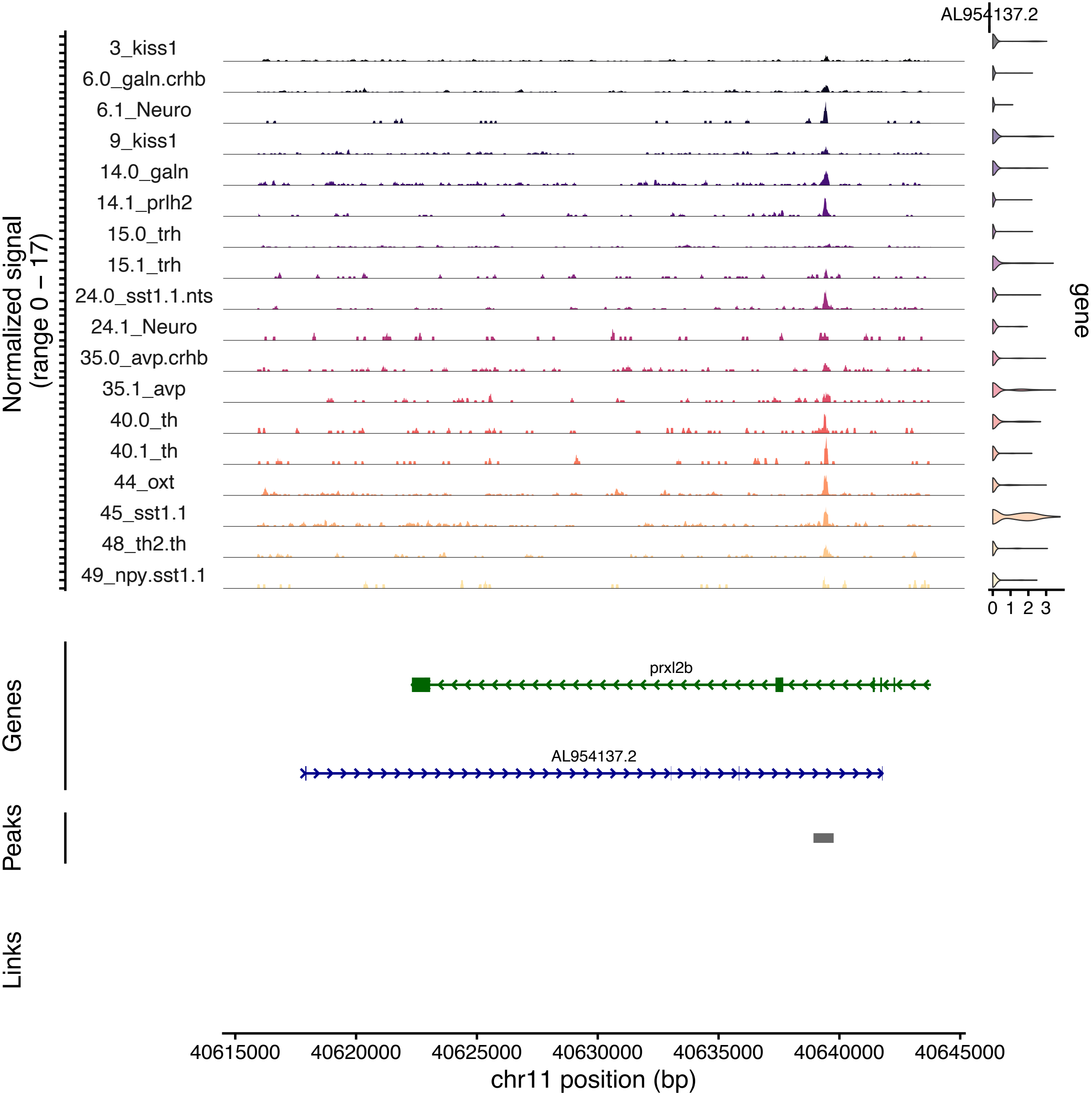

AL954137.2
Normalized signal
(range 0 – 17)
3_kiss1
6.0_galn.crhb
6.1_Neuro
9_kiss1
14.0_galn
14.1_prlh2
15.0_trh
15.1_trh
24.0_sst1.1.nts
24.1_Neuro
35.0_avp.crhb
35.1_avp
40.0_th
40.1_th
44_oxt
45_sst1.1
48_th2.th
49_npy.sst1.1
gene
0 1 2 3
Genes
prxl2b
AL954137.2
Peaks
Links
40615000 40620000 40625000 40630000 40635000 40640000 40645000
chr11 position (bp)

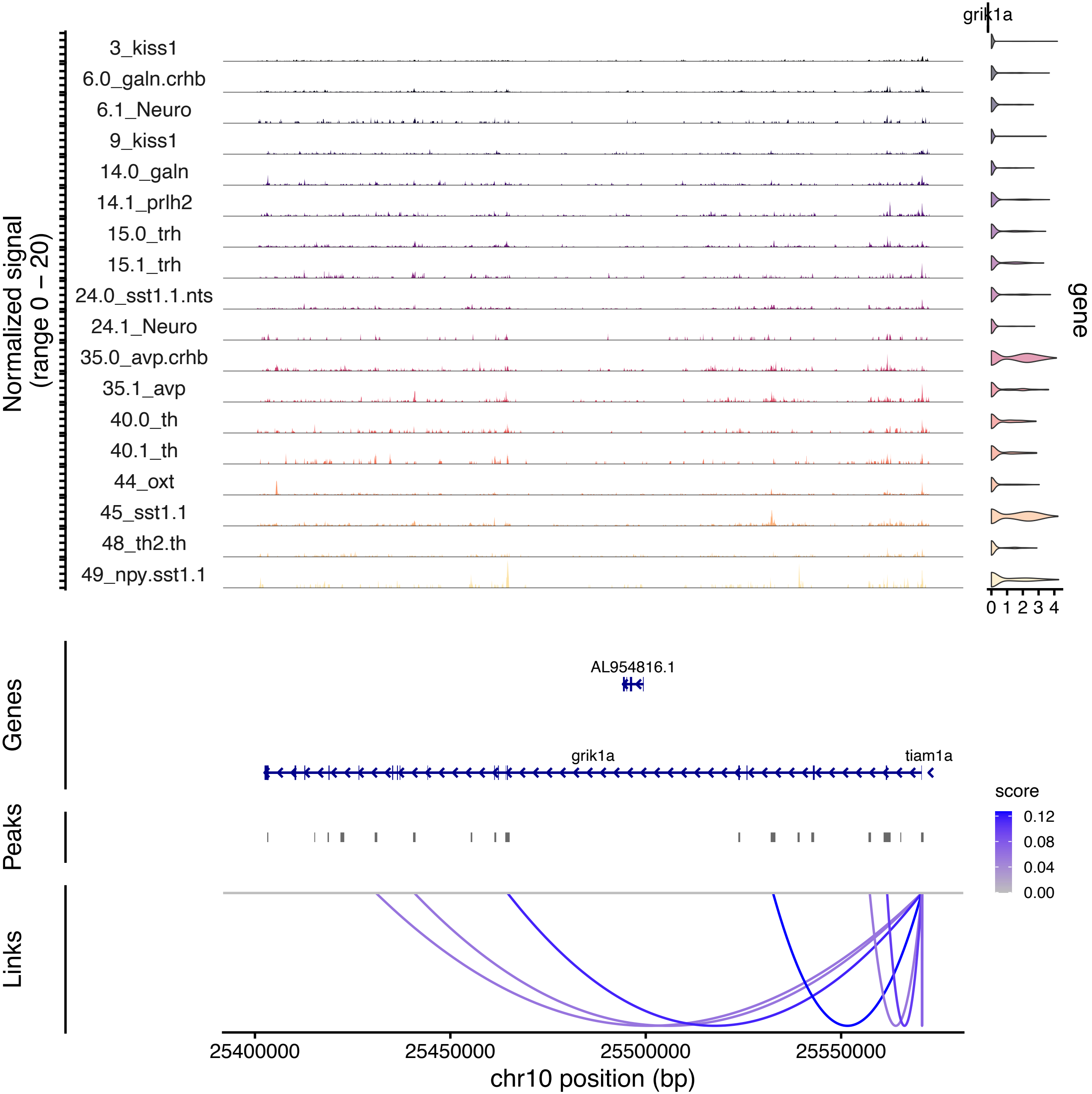

Normalized signal
(range 0 – 20)
3_kiss1
6.0_galn.crhb
6.1_Neuro
9_kiss1
14.0_galn
14.1_prlh2
15.0_trh
15.1_trh
24.0_sst1.1.nts
24.1_Neuro
35.0_avp.crhb
35.1_avp
40.0_th
40.1_th
44_oxt
45_sst1.1
48_th2.th
49_npy.sst1.1
grik1a
gene
0 1 2 3 4
Genes
AL954816.1
grik1a
tiam1a
Peaks
score
0.12
0.08
0.04
0.00
Links
25400000
25450000
25500000
25550000
chr10 position (bp)

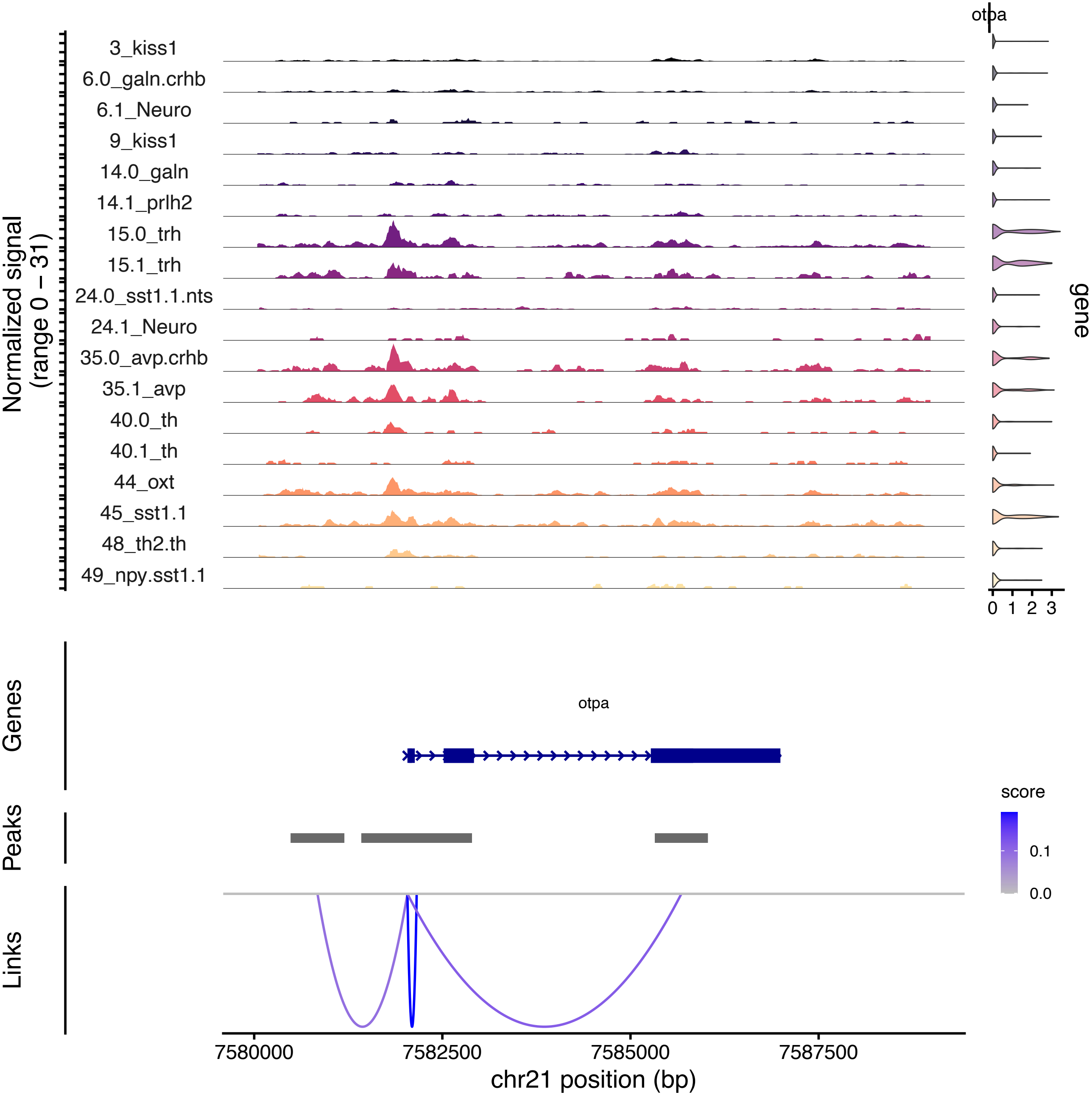

otpa
Normalized signal
(range 0 – 31)
3_kiss1
6.0_galn.crhb
6.1_Neuro
9_kiss1
14.0_galn
14.1_prlh2
15.0_trh
15.1_trh
24.0_sst1.1.nts
24.1_Neuro
35.0_avp.crhb
35.1_avp
40.0_th
40.1_th
44_oxt
45_sst1.1
48_th2.th
49_npy.sst1.1
gene
0 1 2 3
Genes
otpa
Peaks
Links
score
0.1
0.0
7580000 7582500 7585000 7587500
chr21 position (bp)

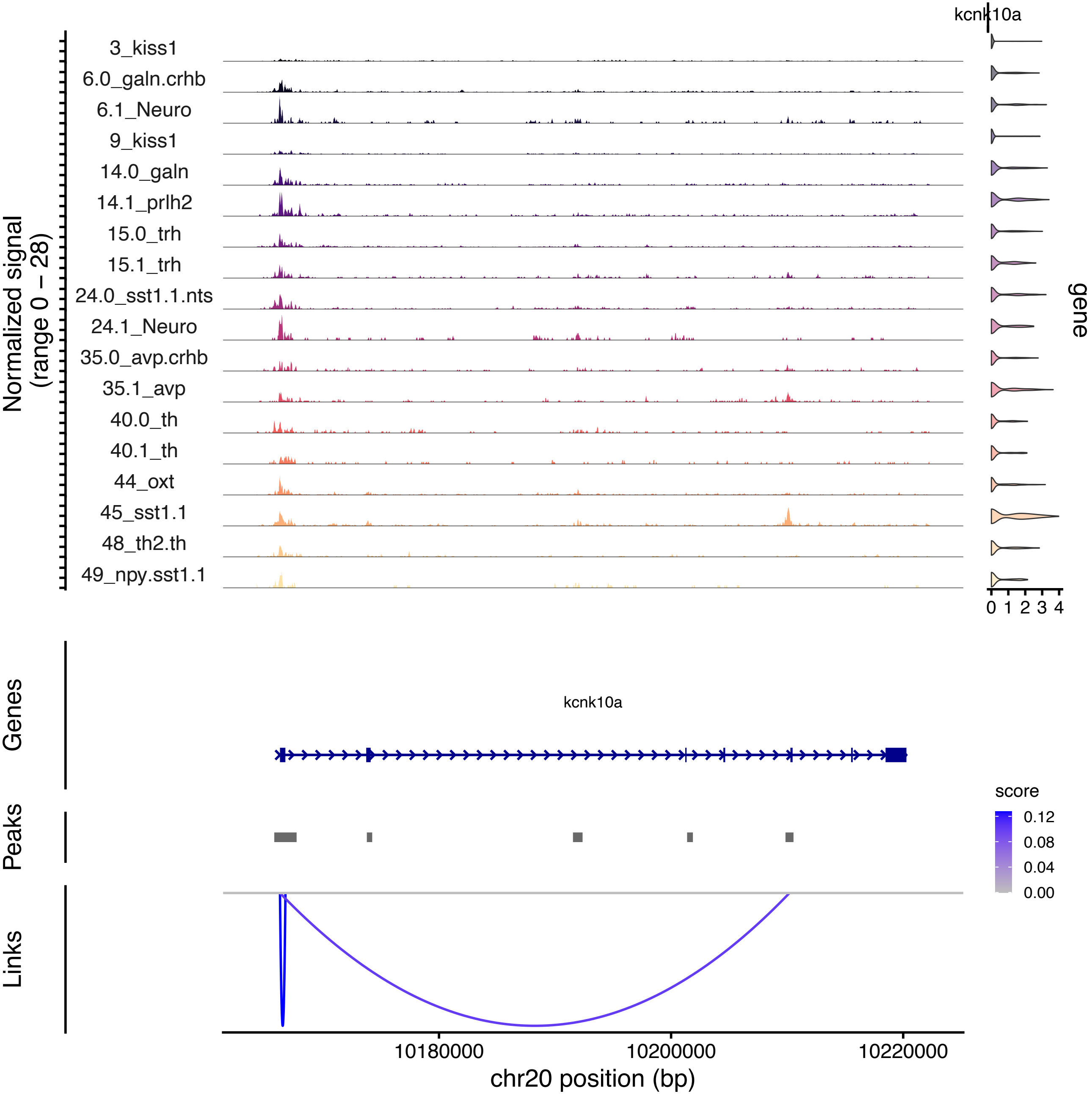

kcnk10a
Normalized signal
(range 0 – 28)
3_kiss1
6.0_galn.crhb
6.1_Neuro
9_kiss1
14.0_galn
14.1_prlh2
15.0_trh
15.1_trh
24.0_sst1.1.nts
24.1_Neuro
35.0_avp.crhb
35.1_avp
40.0_th
40.1_th
44_oxt
45_sst1.1
48_th2.th
49_npy.sst1.1
gene
0 1 2 3 4
Genes
kcnk10a
Peaks
Links
score
0.12
0.08
0.04
0.00
10180000
10200000
10220000
chr20 position (bp)

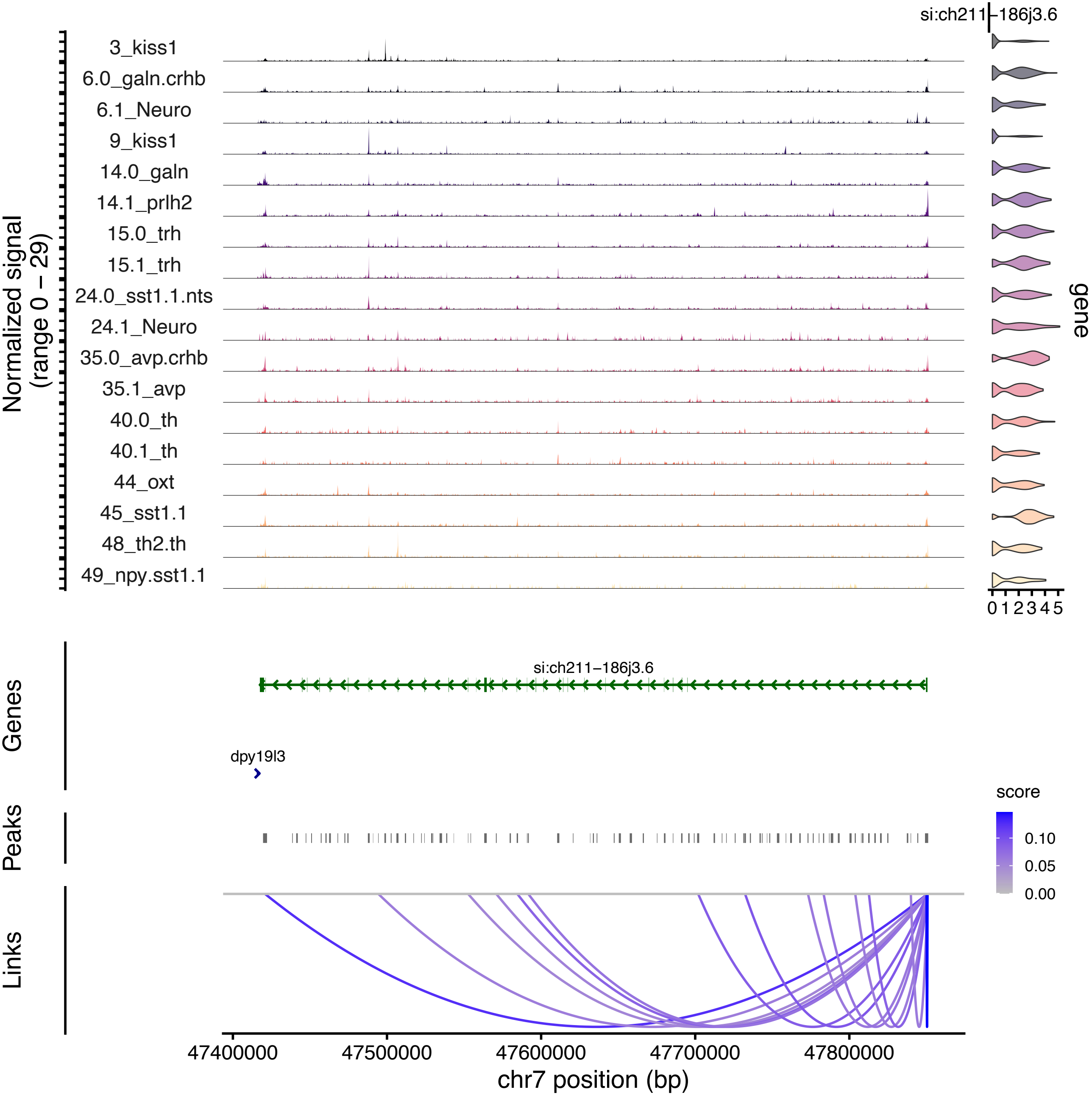

si:ch211–186j3.6
Normalized signal
(range 0 – 29)
3_kiss1
6.0_galn.crhb
6.1_Neuro
9_kiss1
14.0_galn
14.1_prlh2
15.0_trh
15.1_trh
24.0_sst1.1.nts
24.1_Neuro
35.0_avp.crhb
35.1_avp
40.0_th
40.1_th
44_oxt
45_sst1.1
48_th2.th
49_npy.sst1.1
gene
0 1 2 3 4 5
Genes
si:ch211–186j3.6
dpy19l3
Peaks
score
0.10
0.05
0.00
Links
47400000
47500000
47600000
47700000
47800000
chr7 position (bp)

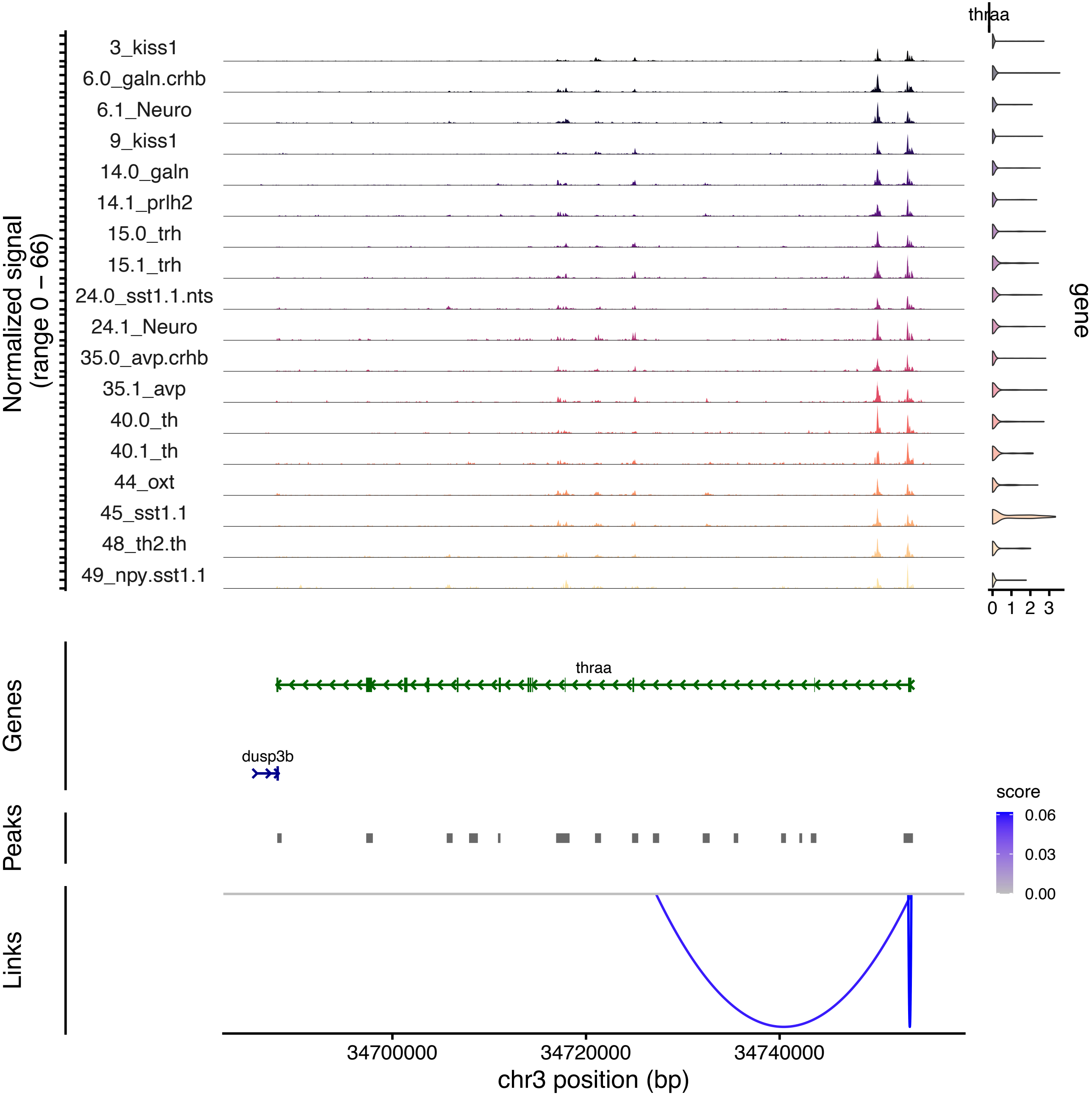

thraa
Normalized signal
(range 0 – 66)
3_kiss1
6.0_galn.crhb
6.1_Neuro
9_kiss1
14.0_galn
14.1_prlh2
15.0_trh
15.1_trh
24.0_sst1.1.nts
24.1_Neuro
35.0_avp.crhb
35.1_avp
40.0_th
40.1_th
44_oxt
45_sst1.1
48_th2.th
49_npy.sst1.1
gene
0 1 2 3
Genes
thraa
dusp3b
Peaks
score
0.06
0.03
0.00
Links
34700000
34720000
34740000
chr3 position (bp)

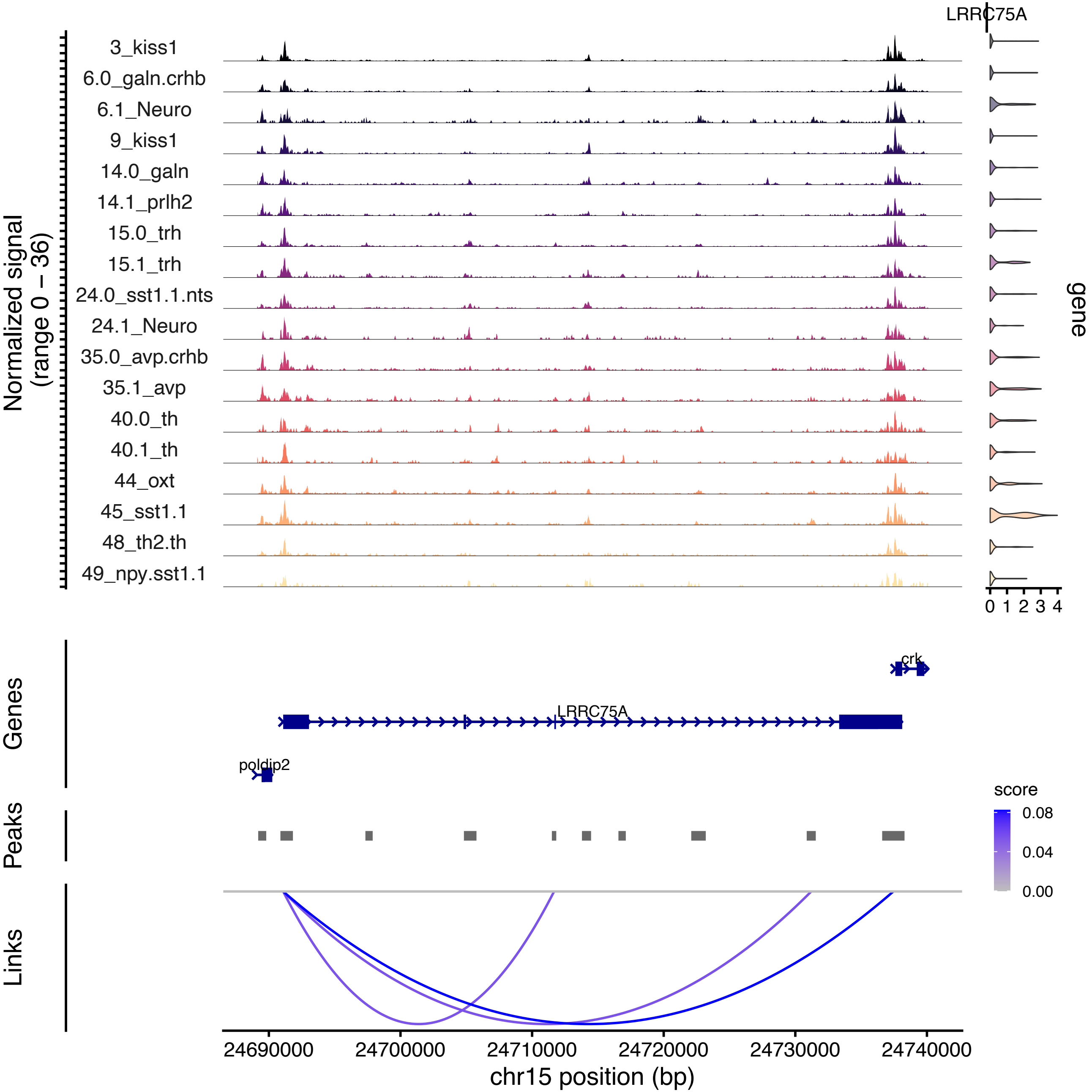

LRRC75A
Normalized signal
(range 0 – 36)
3_kiss1
6.0_galn.crhb
6.1_Neuro
9_kiss1
14.0_galn
14.1_prlh2
15.0_trh
15.1_trh
24.0_sst1.1.nts
24.1_Neuro
35.0_avp.crhb
35.1_avp
40.0_th
40.1_th
44_oxt
45_sst1.1
48_th2.th
49_npy.sst1.1
gene
0 1 2 3 4
Genes
crk
LRRC75A
poldip2
Peaks
score
0.08
0.04
0.00
Links
24690000 24700000 24710000 24720000 24730000 24740000
chr15 position (bp)

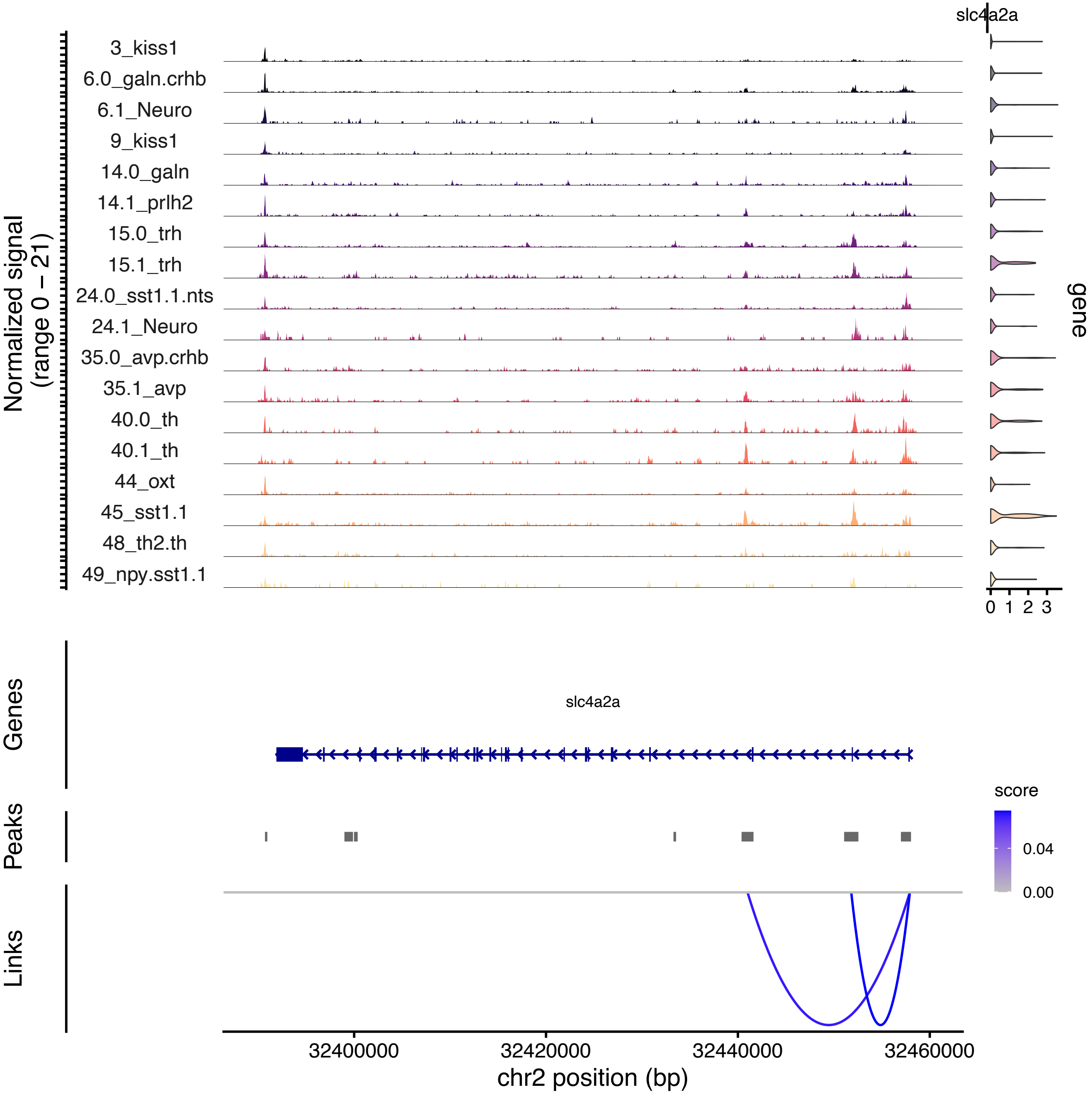

slc4a2a
Normalized signal
(range 0 – 21)
3_kiss1
6.0_galn.crhb
6.1_Neuro
9_kiss1
14.0_galn
14.1_prlh2
15.0_trh
15.1_trh
24.0_sst1.1.nts
24.1_Neuro
35.0_avp.crhb
35.1_avp
40.0_th
40.1_th
44_oxt
45_sst1.1
48_th2.th
49_npy.sst1.1
gene
0 1 2 3
Genes
slc4a2a
Peaks
score
0.04
0.00
Links
32400000
32420000
32440000
32460000
chr2 position (bp)

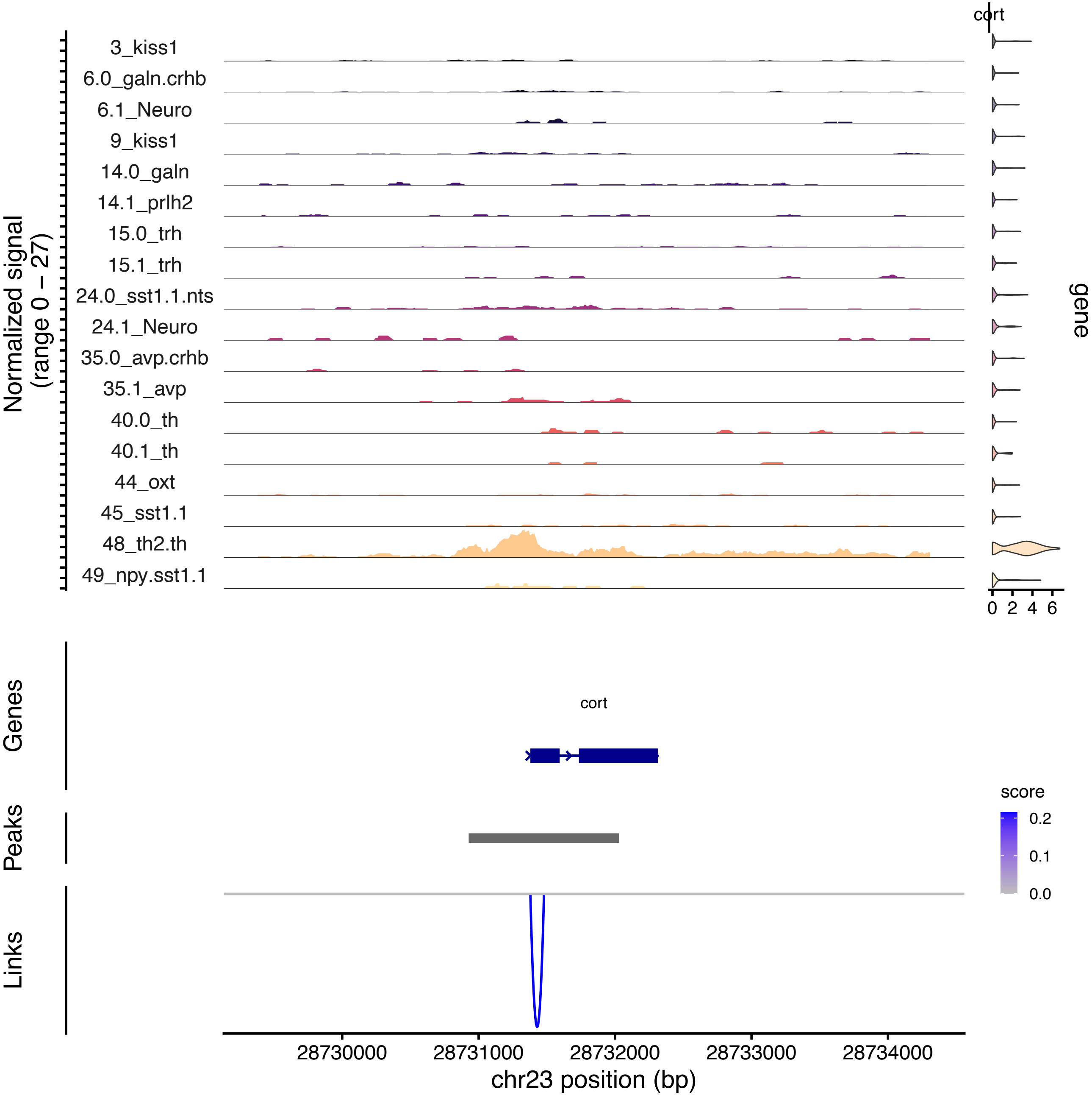

cort
Normalized signal
(range 0 – 27)
3_kiss1
6.0_galn.crhb
6.1_Neuro
9_kiss1
14.0_galn
14.1_prlh2
15.0_trh
15.1_trh
24.0_sst1.1.nts
24.1_Neuro
35.0_avp.crhb
35.1_avp
40.0_th
40.1_th
44_oxt
45_sst1.1
48_th2.th
49_npy.sst1.1
gene
0 2 4 6
Genes
cort
Peaks
score
0.2
0.1
0.0
Links
28730000 28731000 28732000 28733000 28734000
chr23 position (bp)

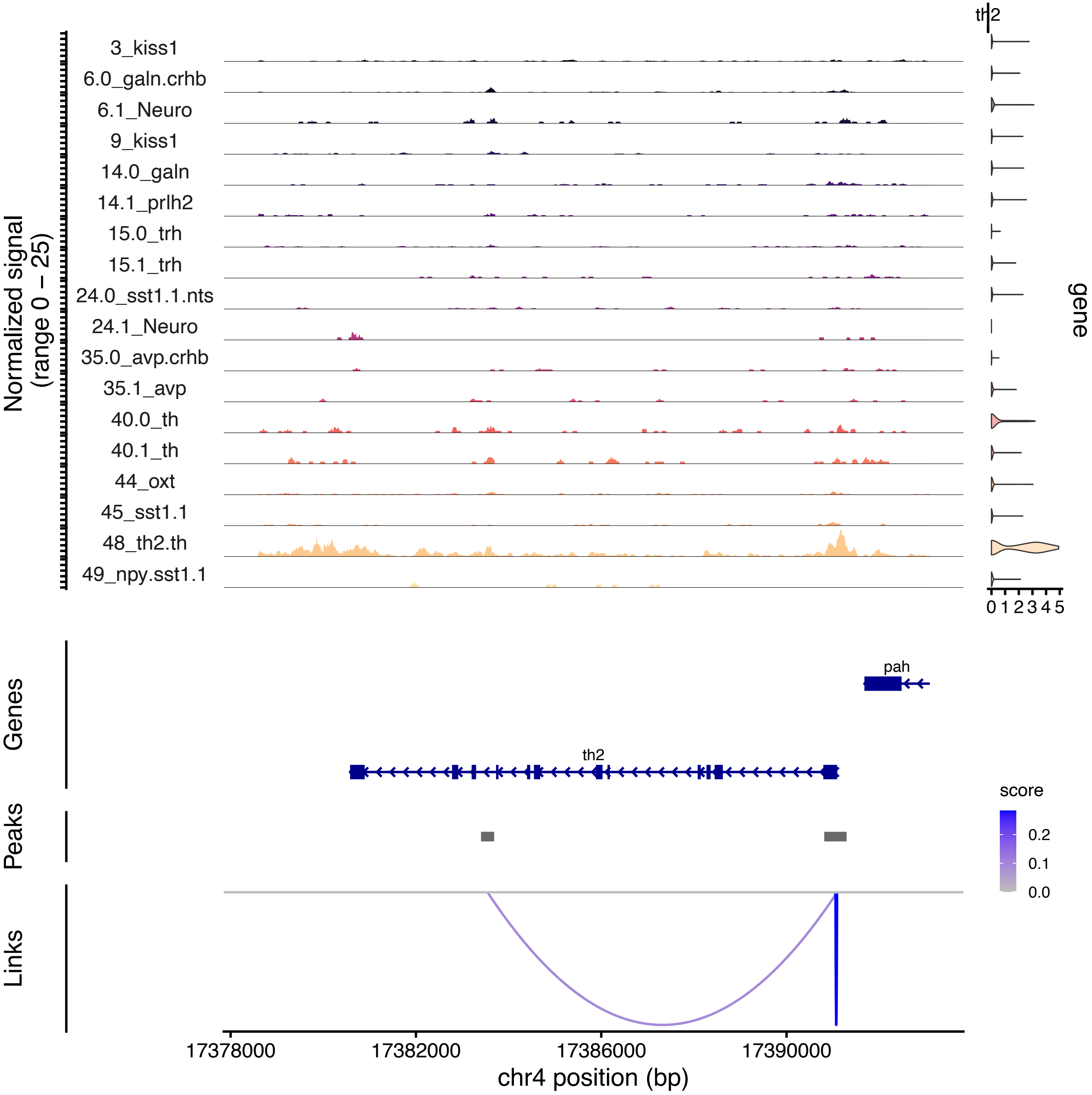

th2
Normalized signal
(range 0 – 25)
3_kiss1
6.0_galn.crhb
6.1_Neuro
9_kiss1
14.0_galn
14.1_prlh2
15.0_trh
15.1_trh
24.0_sst1.1.nts
24.1_Neuro
35.0_avp.crhb
35.1_avp
40.0_th
40.1_th
44_oxt
45_sst1.1
48_th2.th
49_npy.sst1.1
gene
0 1 2 3 4 5
Genes
pah
th2
Peaks
score
0.2
0.1
0.0
Links
17378000
17382000
17386000
17390000
chr4 position (bp)

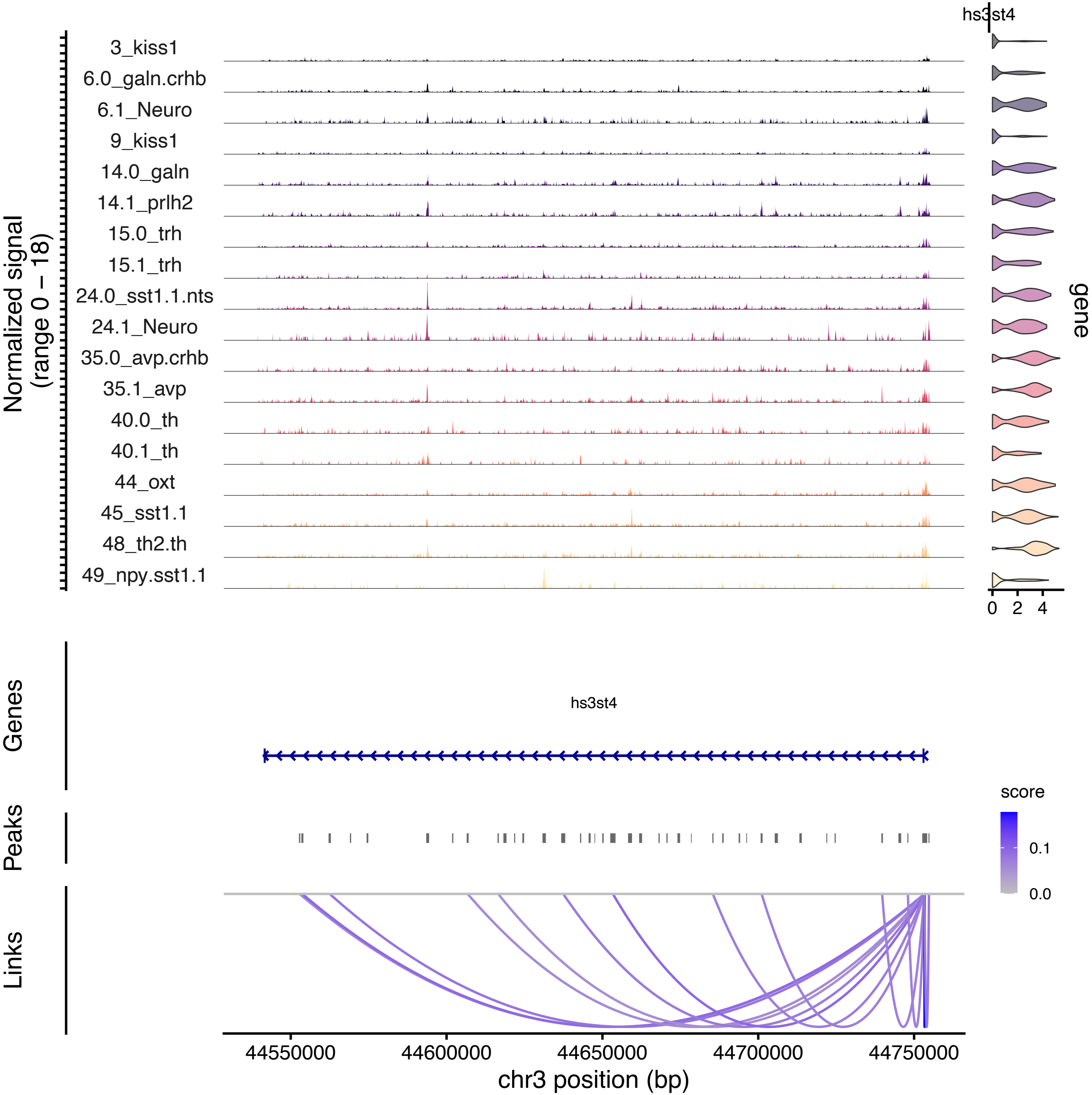

hs3st4
Normalized signal
(range 0 – 18)
3_kiss1
6.0_galn.crhb
6.1_Neuro
9_kiss1
14.0_galn
14.1_prlh2
15.0_trh
15.1_trh
24.0_sst1.1.nts
24.1_Neuro
35.0_avp.crhb
35.1_avp
40.0_th
40.1_th
44_oxt
45_sst1.1
48_th2.th
49_npy.sst1.1
gene
0 2 4
Genes
hs3st4
Peaks
score
0.1
0.0
Links
44550000 44600000 44650000 44700000 44750000
chr3 position (bp)

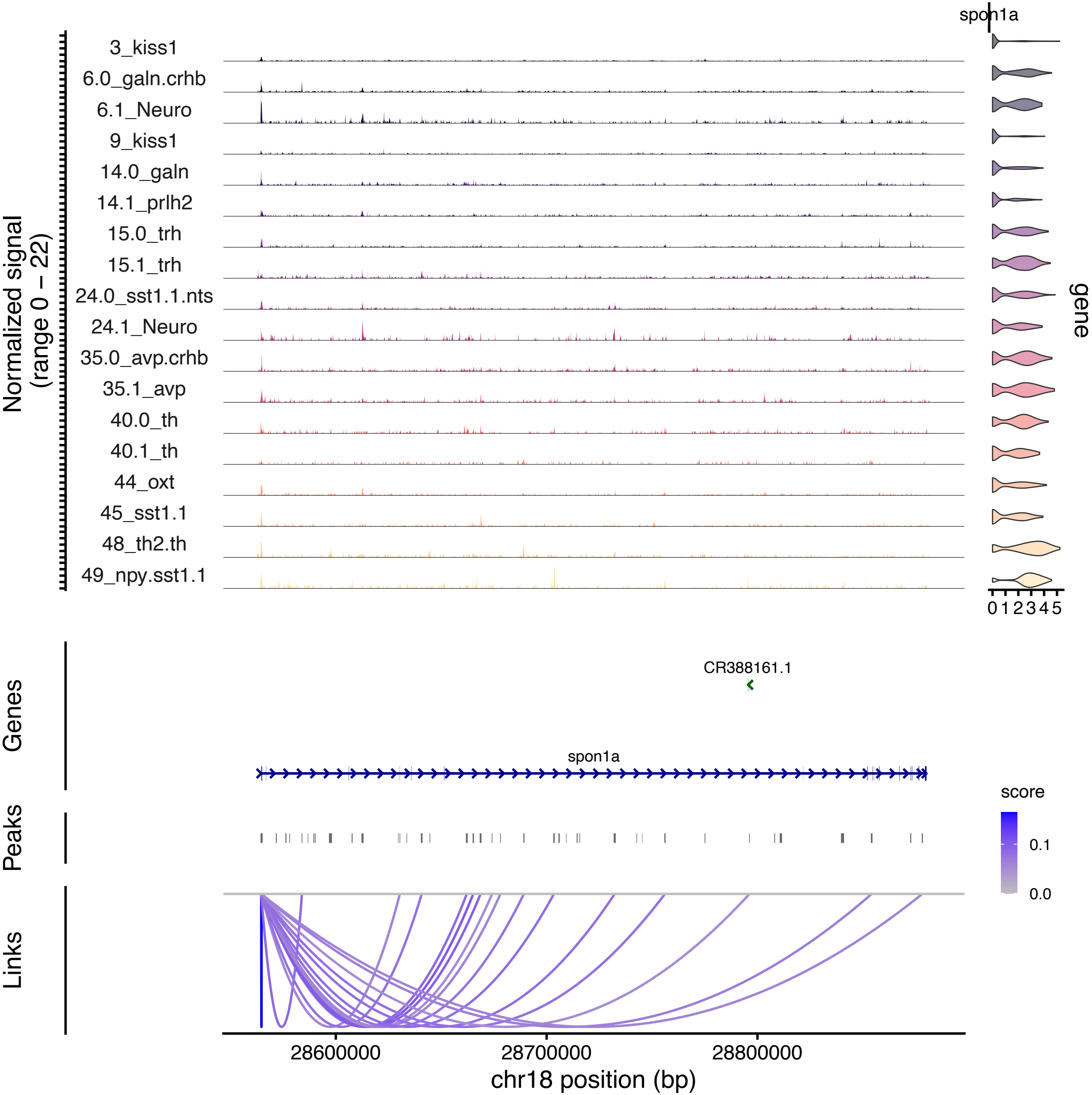


spon1a
Normalized signal
(range 0 – 22)
3_kiss1
6.0_galn.crhb
6.1_Neuro
9_kiss1
14.0_galn
14.1_prlh2
15.0_trh
15.1_trh
24.0_sst1.1.nts
24.1_Neuro
35.0_avp.crhb
35.1_avp
40.0_th
40.1_th
44_oxt
45_sst1.1
48_th2.th
49_npy.sst1.1
gene
0 1 2 3 4 5
Genes
CR388161.1
spon1a
Peaks
score
0.1
0.0
Links
28600000
28700000
28800000
chr18 position (bp)

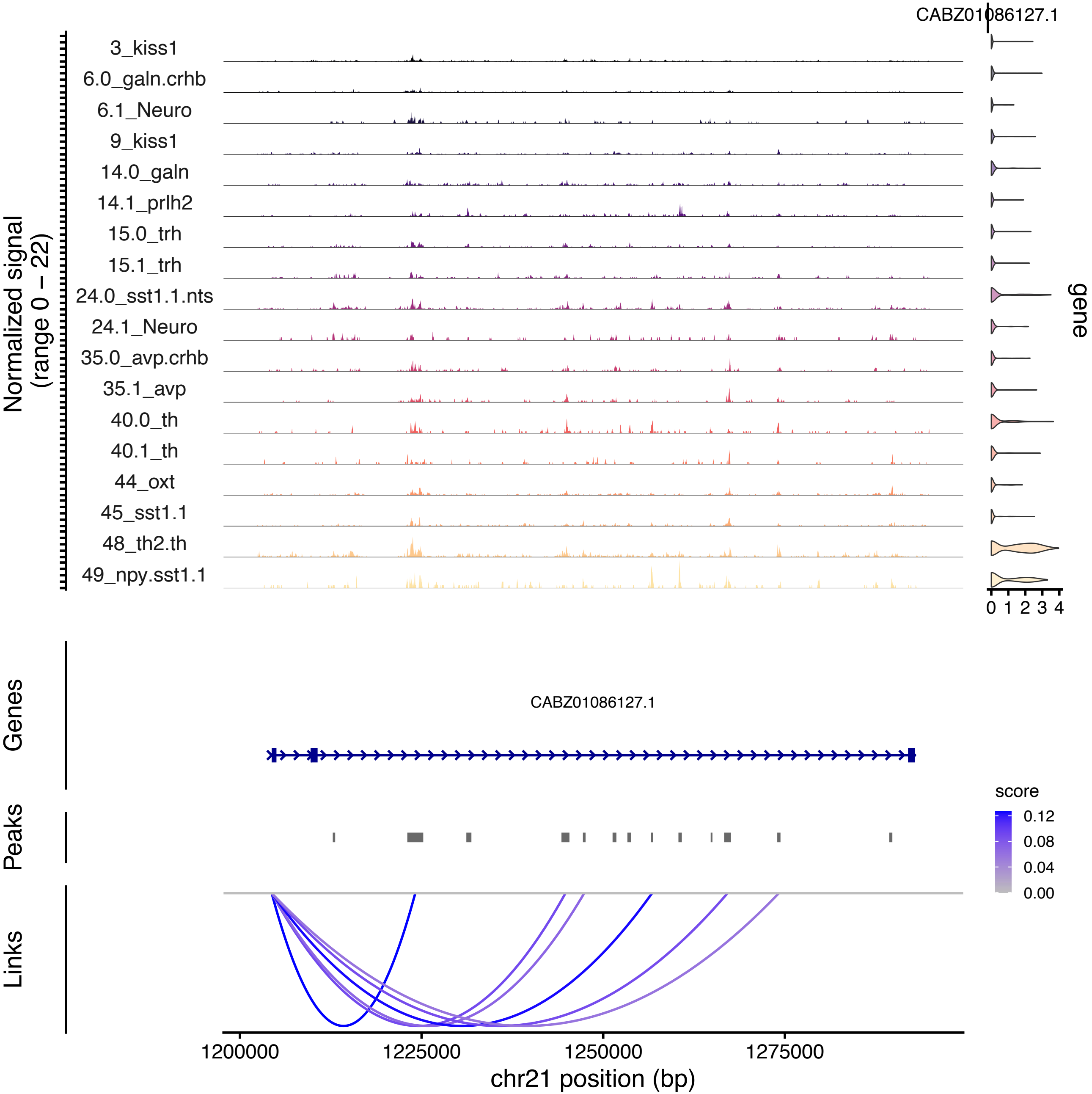

CABZ01086127.1
Normalized signal
(range 0 – 22)
3_kiss1
6.0_galn.crhb
6.1_Neuro
9_kiss1
14.0_galn
14.1_prlh2
15.0_trh
15.1_trh
24.0_sst1.1.nts
24.1_Neuro
35.0_avp.crhb
35.1_avp
40.0_th
40.1_th
44_oxt
45_sst1.1
48_th2.th
49_npy.sst1.1
gene
0 1 2 3 4
Genes
CABZ01086127.1
Peaks
score
0.12
0.08
0.04
0.00
Links
1200000 1225000 1250000 1275000
chr21 position (bp)

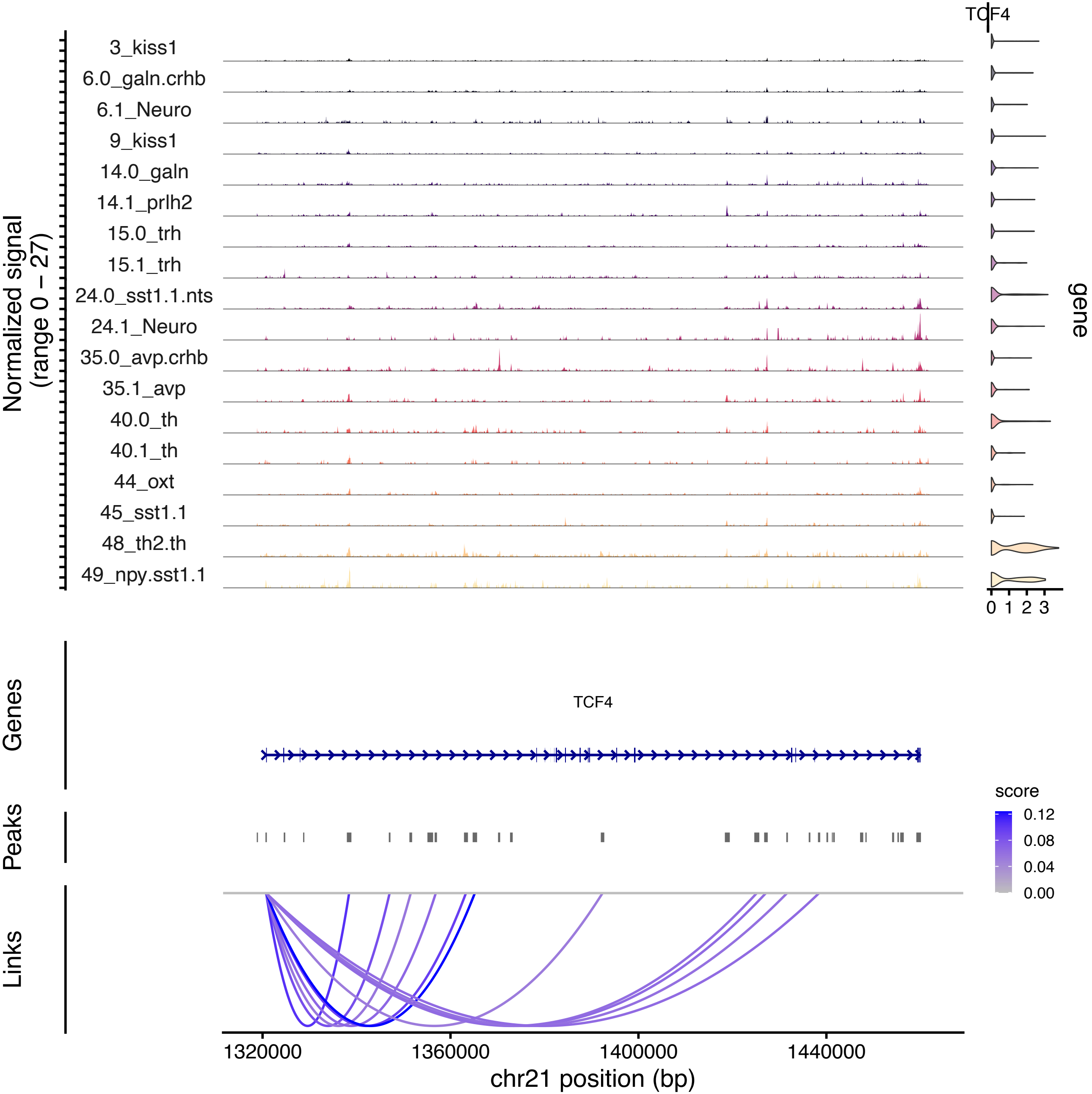

TCF4
Normalized signal
(range 0 – 27)
3_kiss1
6.0_galn.crhb
6.1_Neuro
9_kiss1
14.0_galn
14.1_prlh2
15.0_trh
15.1_trh
24.0_sst1.1.nts
24.1_Neuro
35.0_avp.crhb
35.1_avp
40.0_th
40.1_th
44_oxt
45_sst1.1
48_th2.th
49_npy.sst1.1
gene
0 1 2 3
Genes
TCF4
Peaks
score
0.12
0.08
0.04
0.00
Links
1320000
1360000
1400000
1440000
chr21 position (bp)

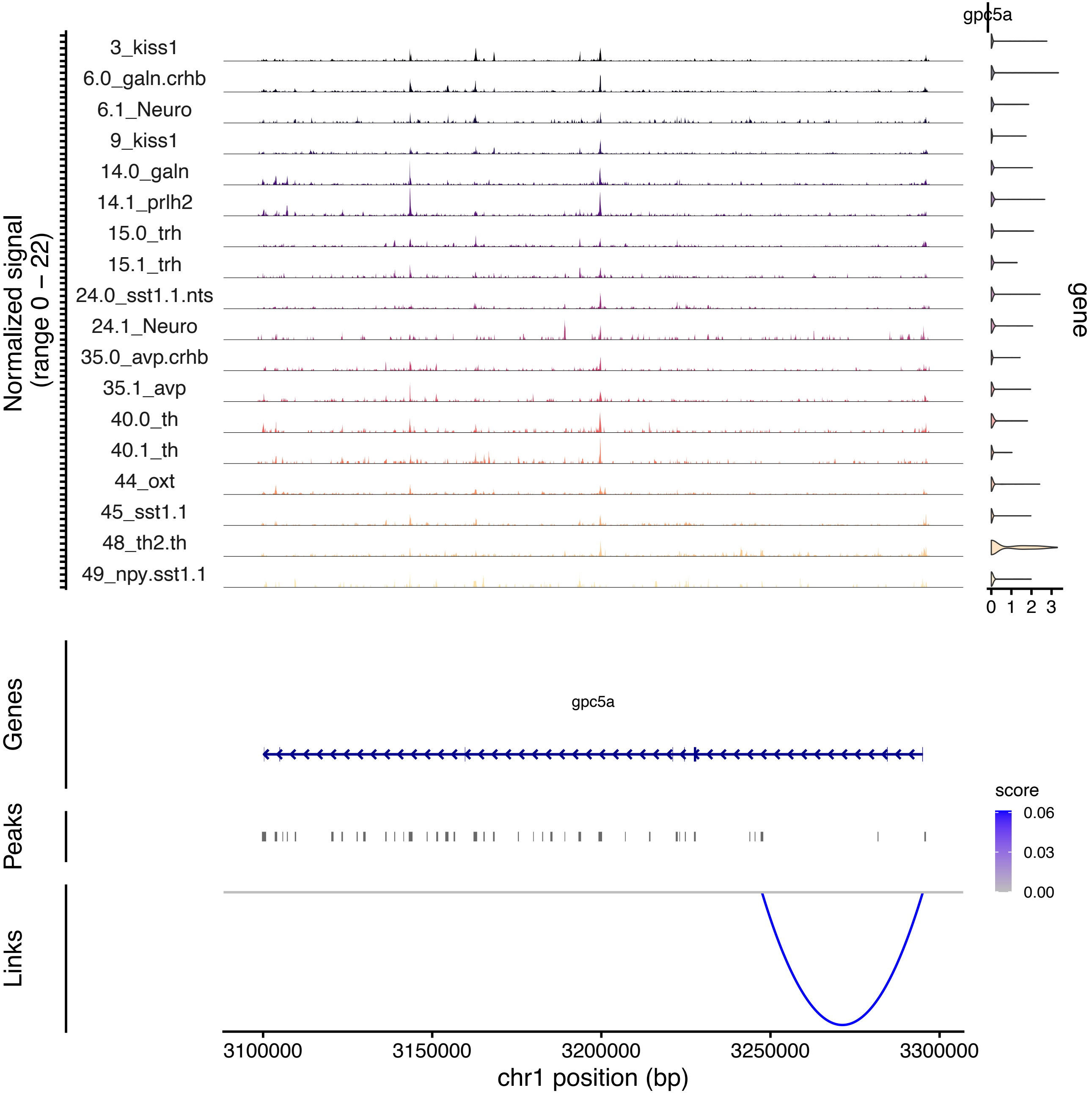

Normalized signal
(range 0 – 22)
3_kiss1
6.0_galn.crhb
6.1_Neuro
9_kiss1
14.0_galn
14.1_prlh2
15.0_trh
15.1_trh
24.0_sst1.1.nts
24.1_Neuro
35.0_avp.crhb
35.1_avp
40.0_th
40.1_th
44_oxt
45_sst1.1
48_th2.th
49_npy.sst1.1
gpc5a
gene
0 1 2 3
Genes
gpc5a
Peaks
Links
score
0.06
0.03
0.00
3100000 3150000 3200000 3250000 3300000
chr1 position (bp)

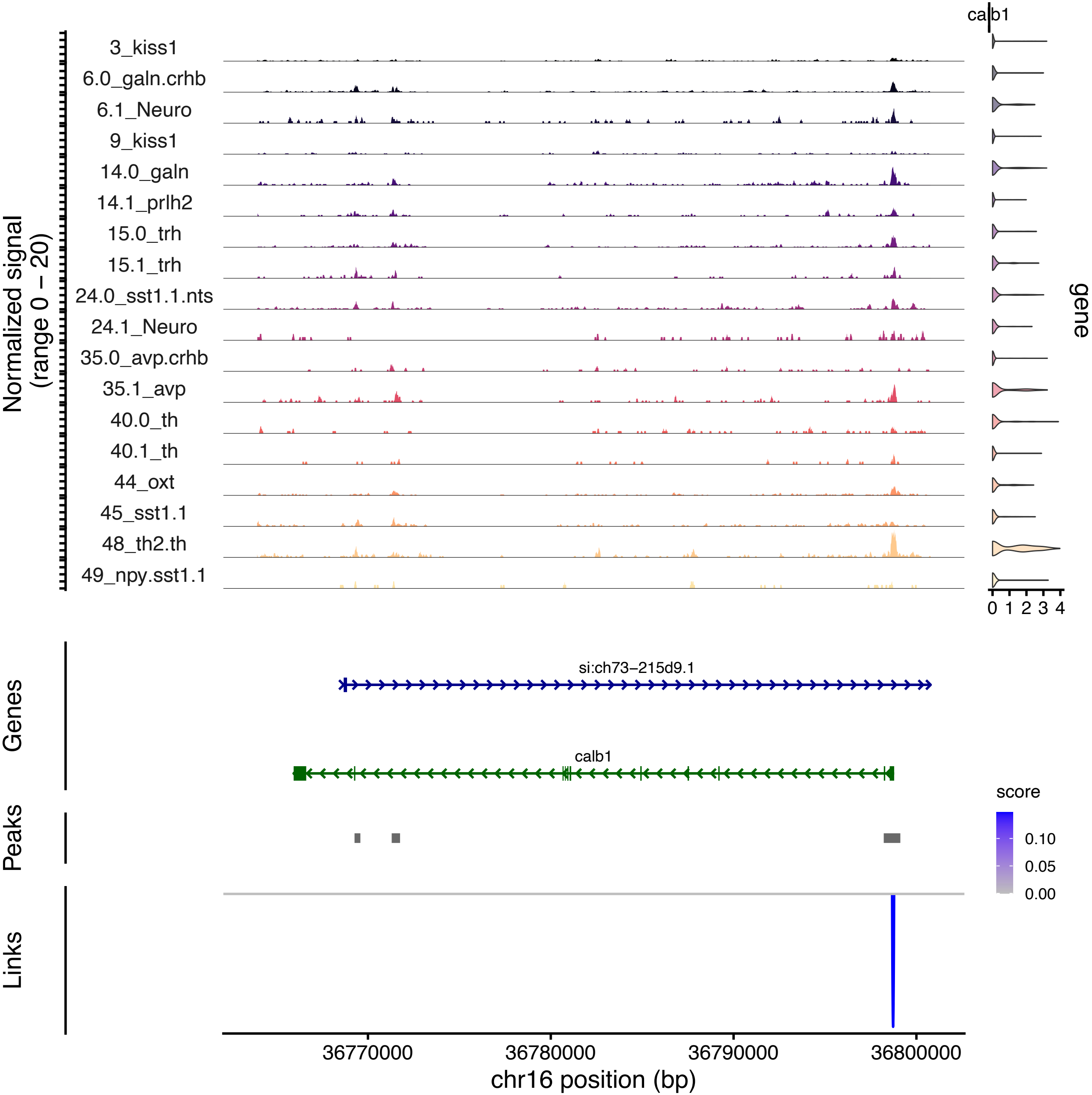

calb1
Normalized signal
(range 0 – 20)
3_kiss1
6.0_galn.crhb
6.1_Neuro
9_kiss1
14.0_galn
14.1_prlh2
15.0_trh
15.1_trh
24.0_sst1.1.nts
24.1_Neuro
35.0_avp.crhb
35.1_avp
40.0_th
40.1_th
44_oxt
45_sst1.1
48_th2.th
49_npy.sst1.1
gene
0 1 2 3 4
Genes
si:ch73–215d9.1
calb1
Peaks
Links
score
0.10
0.05
0.00
36770000
36780000
36790000
36800000
chr16 position (bp)

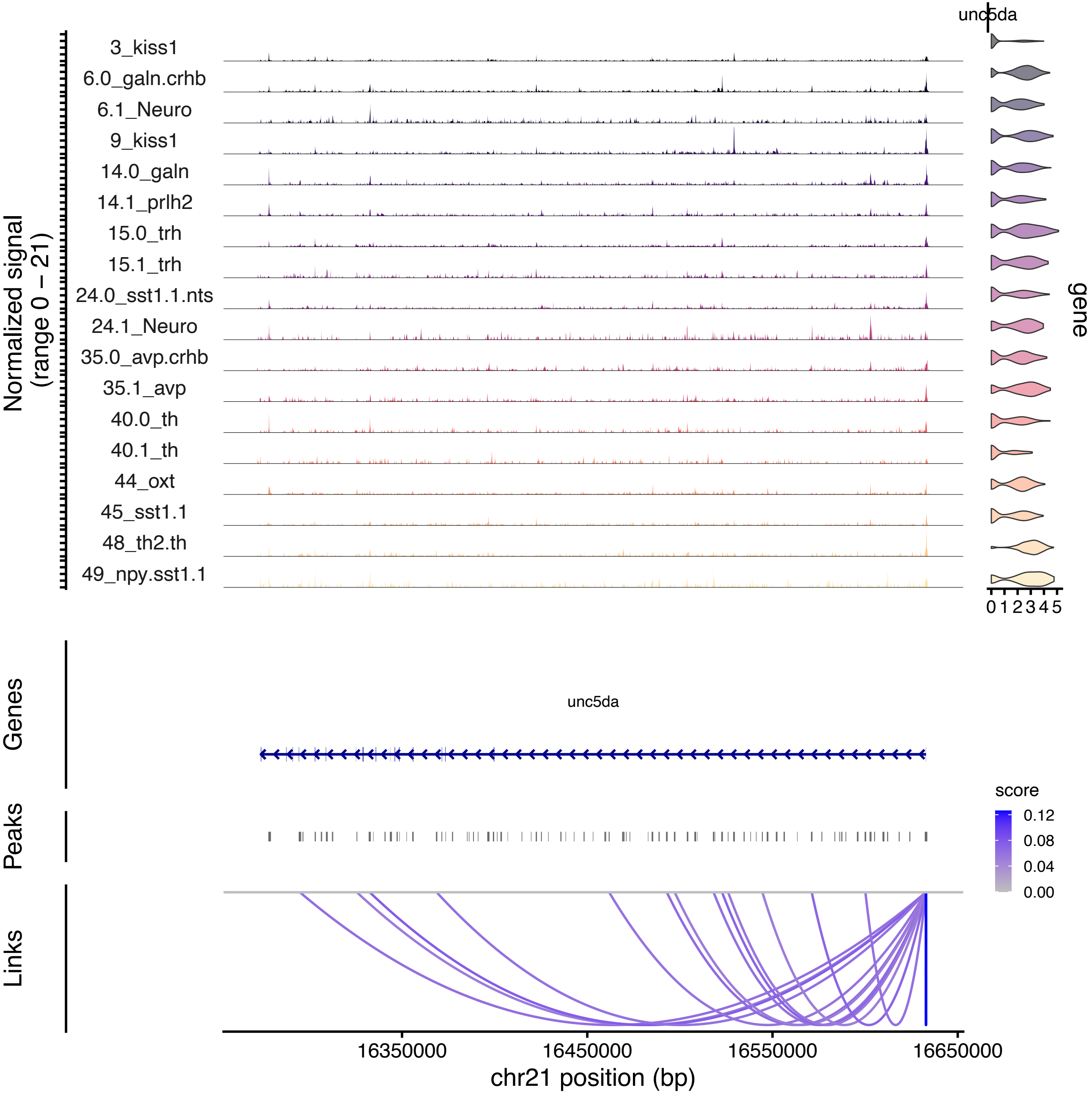

unc5da
Normalized signal
(range 0 – 21)
3_kiss1
6.0_galn.crhb
6.1_Neuro
9_kiss1
14.0_galn
14.1_prlh2
15.0_trh
15.1_trh
24.0_sst1.1.nts
24.1_Neuro
35.0_avp.crhb
35.1_avp
40.0_th
40.1_th
44_oxt
45_sst1.1
48_th2.th
49_npy.sst1.1
gene
0 1 2 3 4 5
Genes
unc5da
Peaks
score
0.12
0.08
0.04
0.00
Links
16350000
16450000
16550000
16650000
chr21 position (bp)

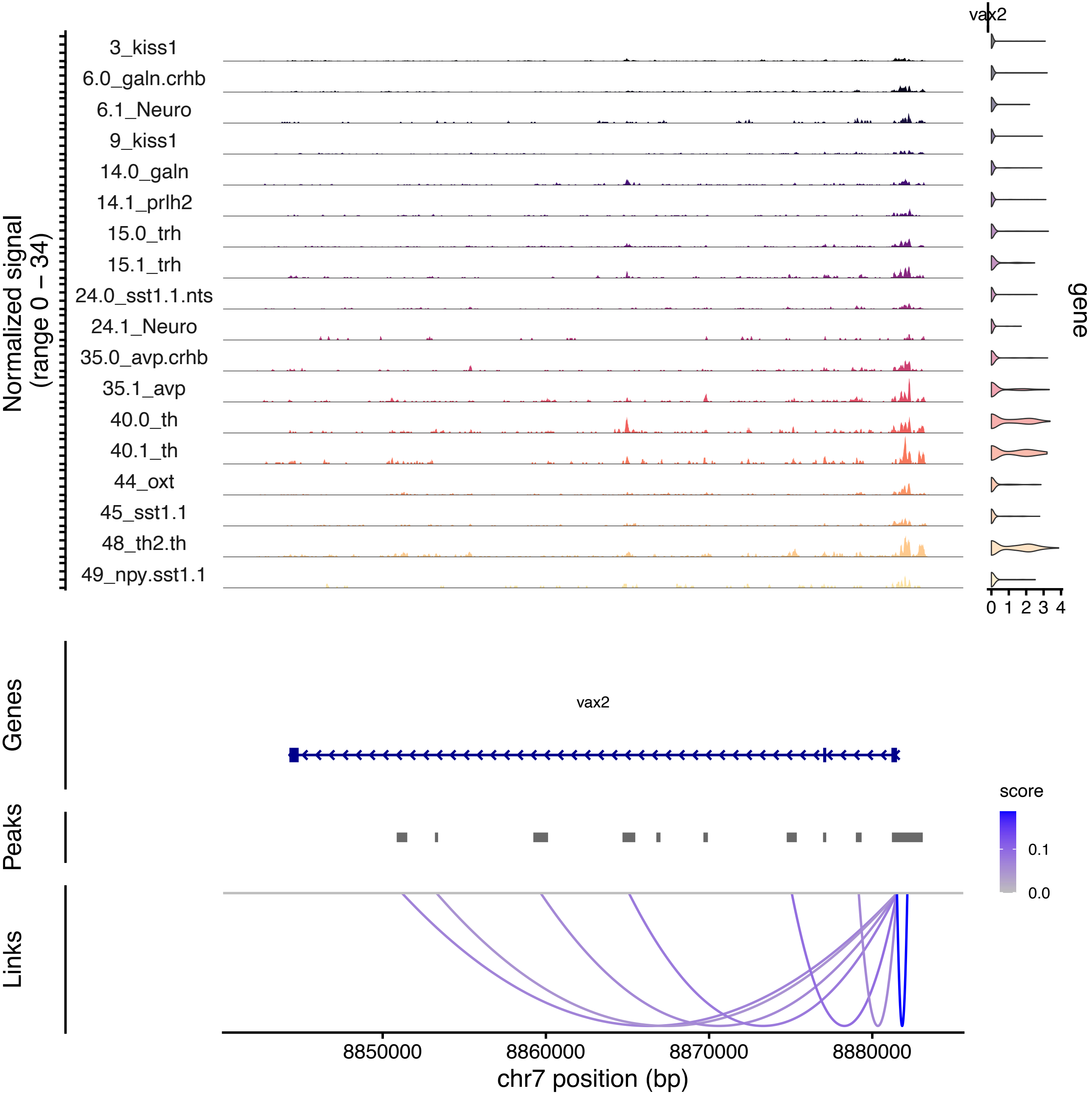

vax2
Normalized signal
(range 0 – 34)
3_kiss1
6.0_galn.crhb
6.1_Neuro
9_kiss1
14.0_galn
14.1_prlh2
15.0_trh
15.1_trh
24.0_sst1.1.nts
24.1_Neuro
35.0_avp.crhb
35.1_avp
40.0_th
40.1_th
44_oxt
45_sst1.1
48_th2.th
49_npy.sst1.1
gene
0 1 2 3 4
Genes
vax2
Peaks
score
0.1
0.0
Links
8850000 8860000 8870000 8880000
chr7 position (bp)

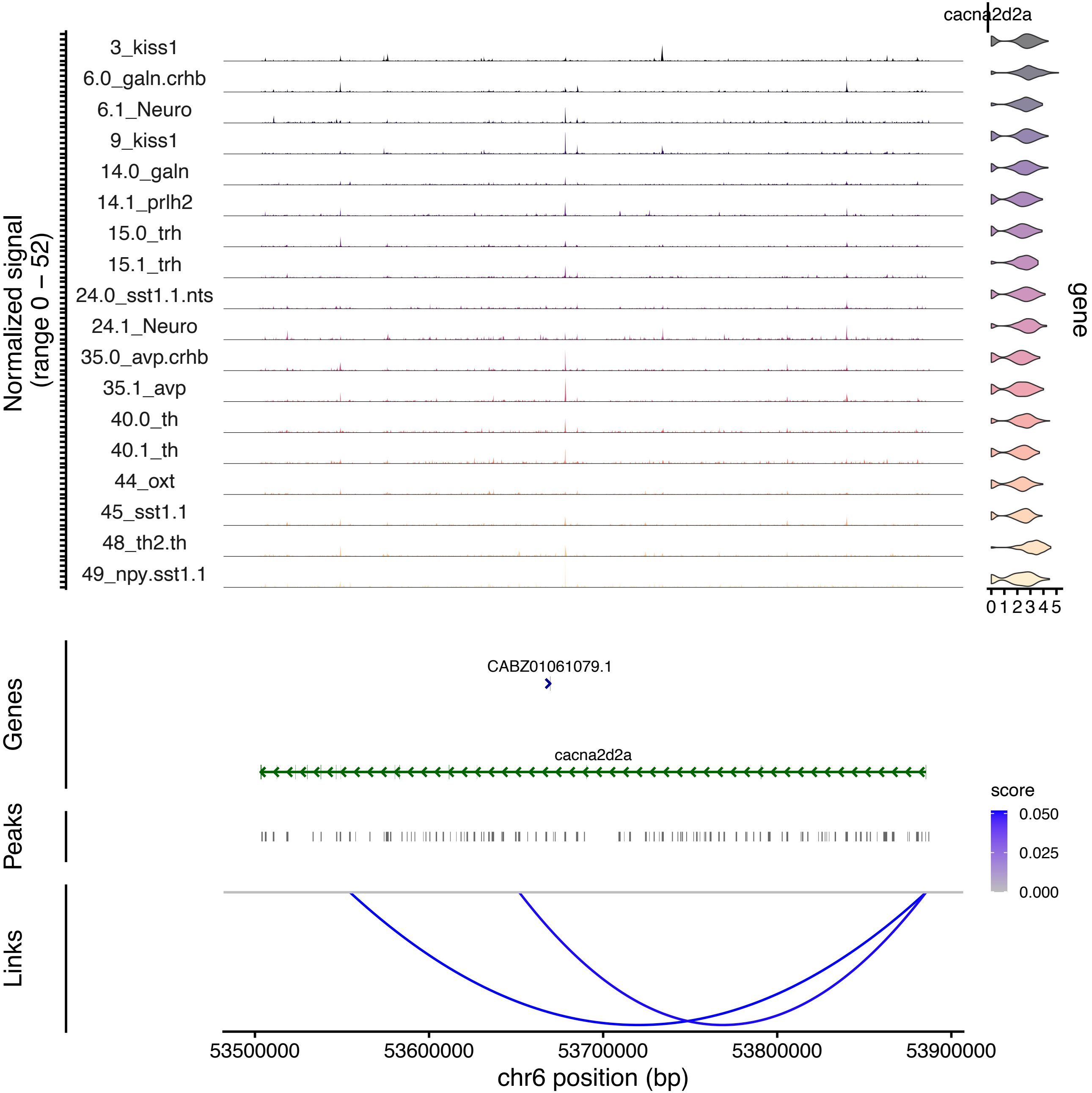

cacna2d2a
Normalized signal
(range 0 – 52)
3_kiss1
6.0_galn.crhb
6.1_Neuro
9_kiss1
14.0_galn
14.1_prlh2
15.0_trh
15.1_trh
24.0_sst1.1.nts
24.1_Neuro
35.0_avp.crhb
35.1_avp
40.0_th
40.1_th
44_oxt
45_sst1.1
48_th2.th
49_npy.sst1.1
gene
0 1 2 3 4 5
Genes
CABZ01061079.1
cacna2d2a
Peaks
Links
score
0.050
0.025
0.000
53500000
53600000
53700000
53800000
53900000
chr6 position (bp)

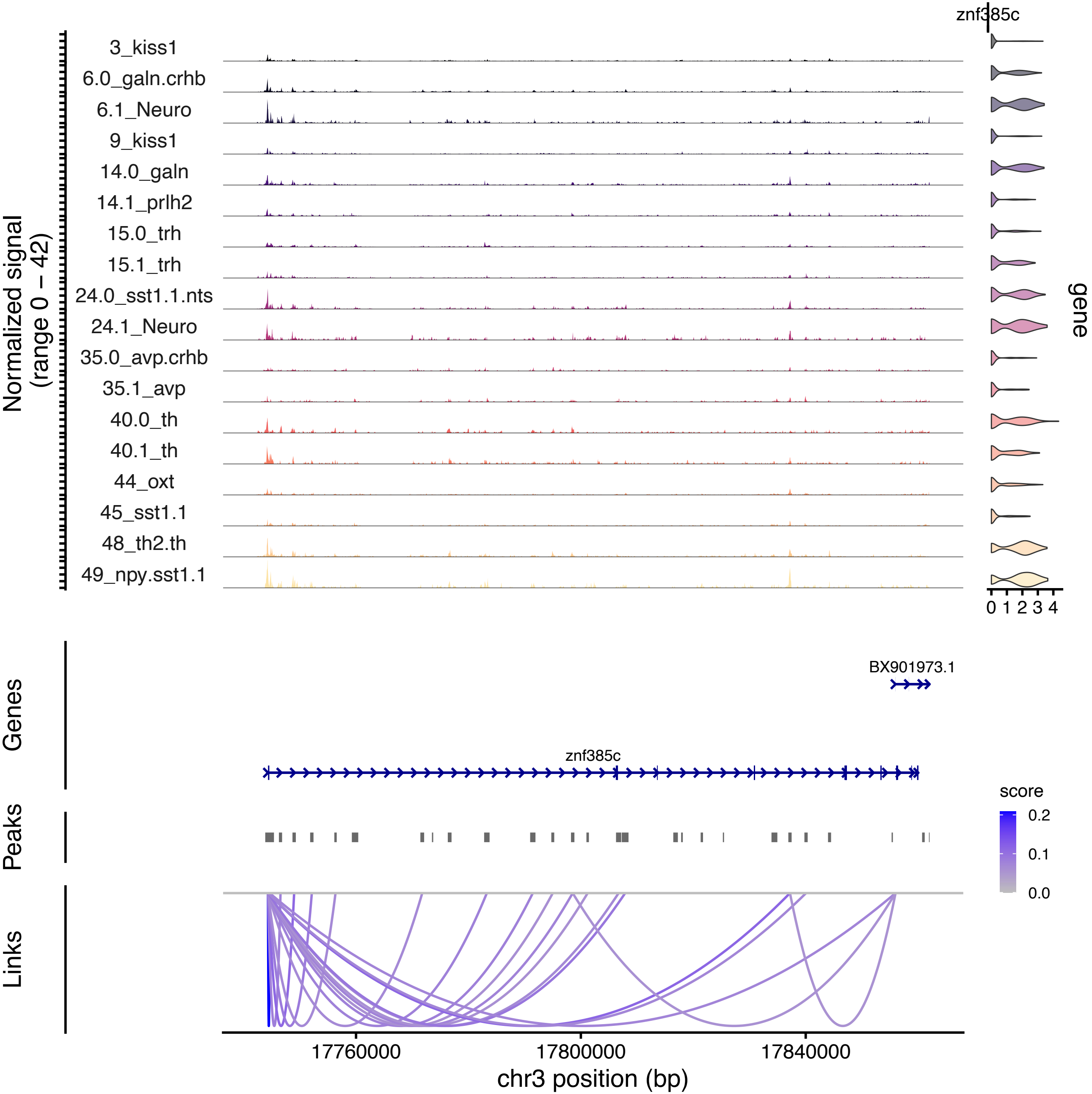

znf385c
Normalized signal
(range 0 – 42)
3_kiss1
6.0_galn.crhb
6.1_Neuro
9_kiss1
14.0_galn
14.1_prlh2
15.0_trh
15.1_trh
24.0_sst1.1.nts
24.1_Neuro
35.0_avp.crhb
35.1_avp
40.0_th
40.1_th
44_oxt
45_sst1.1
48_th2.th
49_npy.sst1.1
gene
0 1 2 3 4
Genes
BX901973.1
znf385c
Peaks
Links
score
0.2
0.1
0.0
17760000
17800000
17840000
chr3 position (bp)

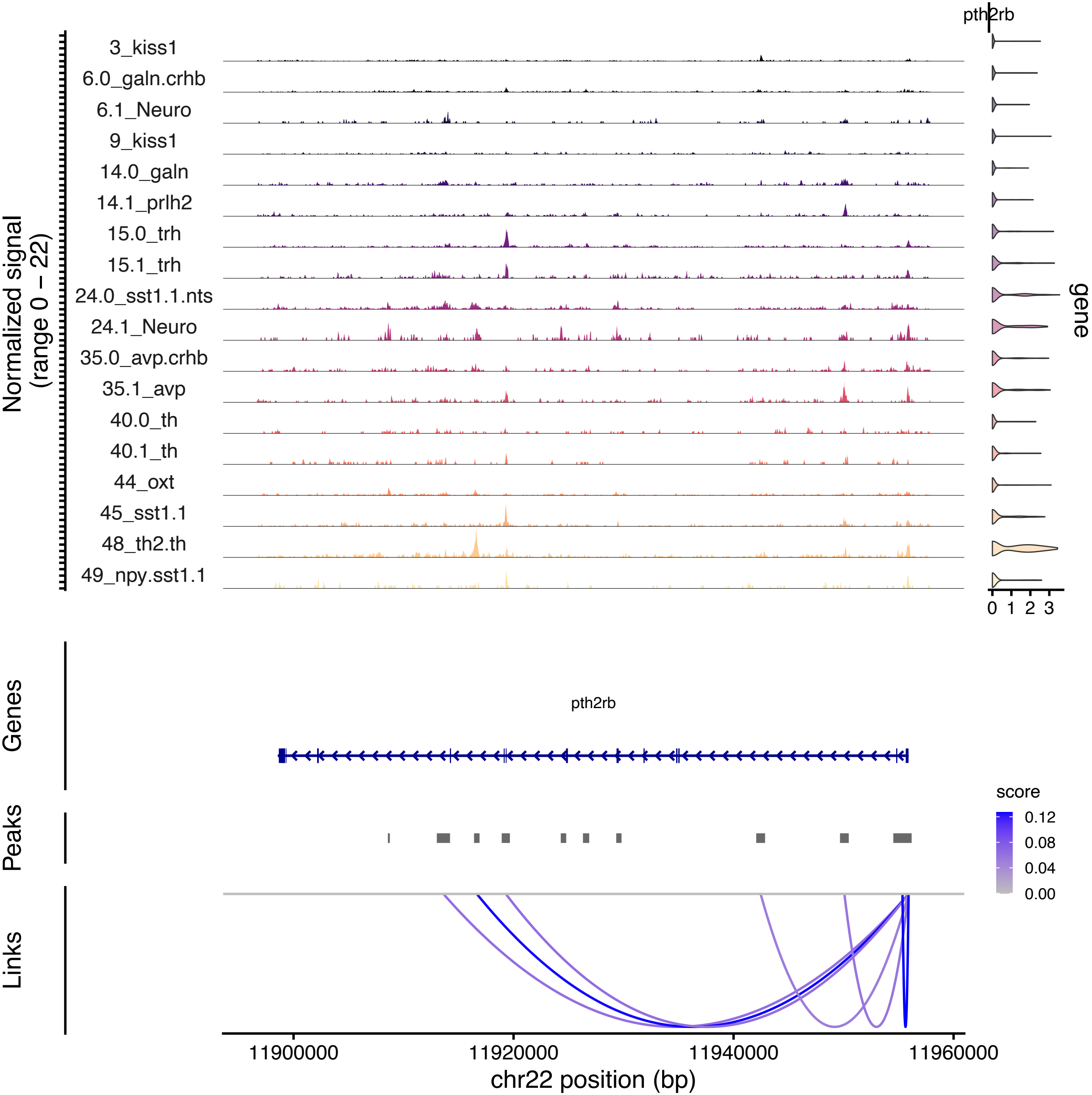

pth2rb
Normalized signal
(range 0 – 22)
3_kiss1
6.0_galn.crhb
6.1_Neuro
9_kiss1
14.0_galn
14.1_prlh2
15.0_trh
15.1_trh
24.0_sst1.1.nts
24.1_Neuro
35.0_avp.crhb
35.1_avp
40.0_th
40.1_th
44_oxt
45_sst1.1
48_th2.th
49_npy.sst1.1
gene
0 1 2 3
Genes
pth2rb
Peaks
score
0.12
0.08
0.04
0.00
Links
11900000 11920000 11940000 11960000
chr22 position (bp)

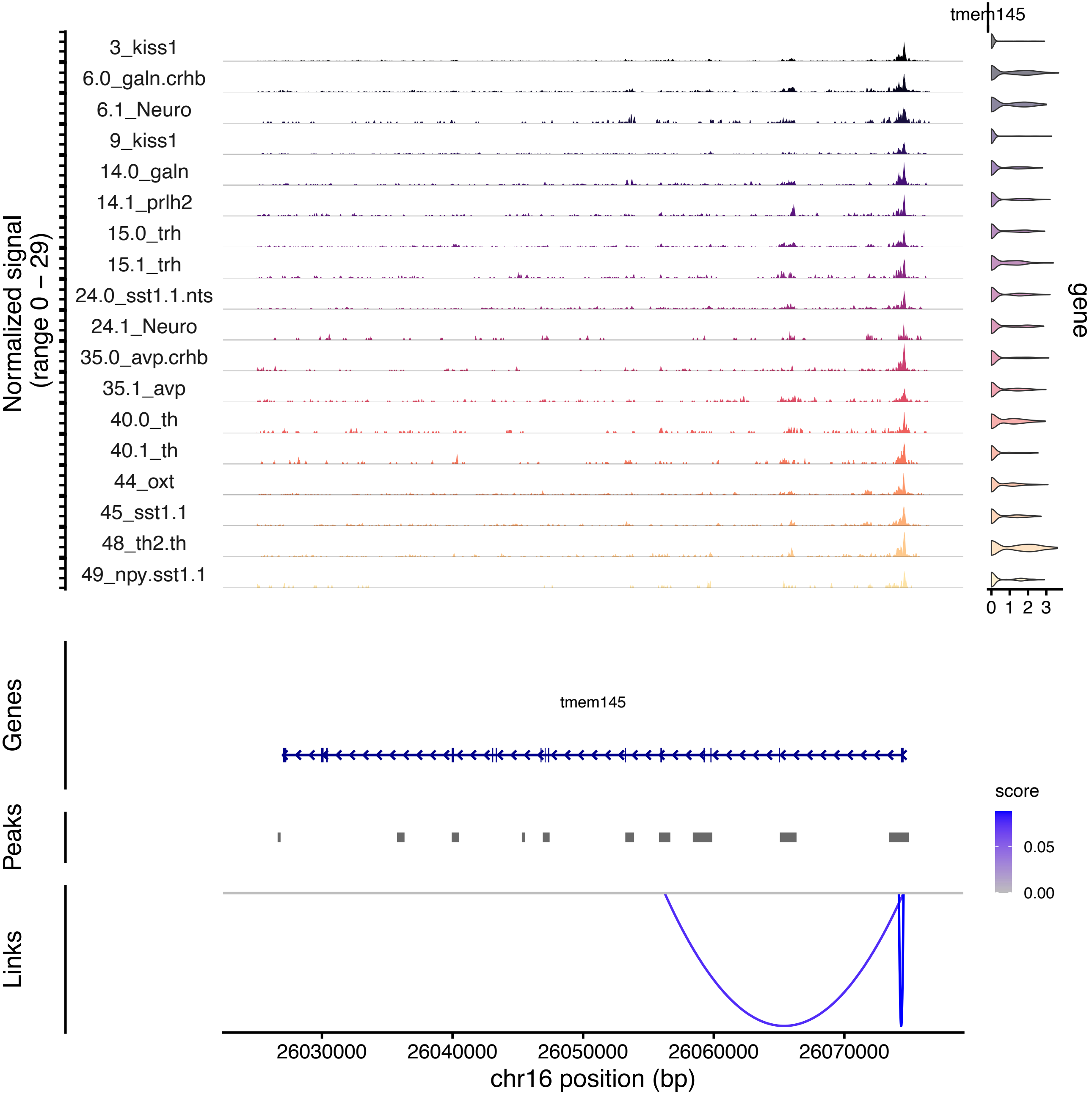

tmem145
Normalized signal
(range 0 – 29)
3_kiss1
6.0_galn.crhb
6.1_Neuro
9_kiss1
14.0_galn
14.1_prlh2
15.0_trh
15.1_trh
24.0_sst1.1.nts
24.1_Neuro
35.0_avp.crhb
35.1_avp
40.0_th
40.1_th
44_oxt
45_sst1.1
48_th2.th
49_npy.sst1.1
gene
0 1 2 3
Genes
tmem145
Peaks
score
0.05
0.00
Links
26030000 26040000 26050000 26060000 26070000
chr16 position (bp)

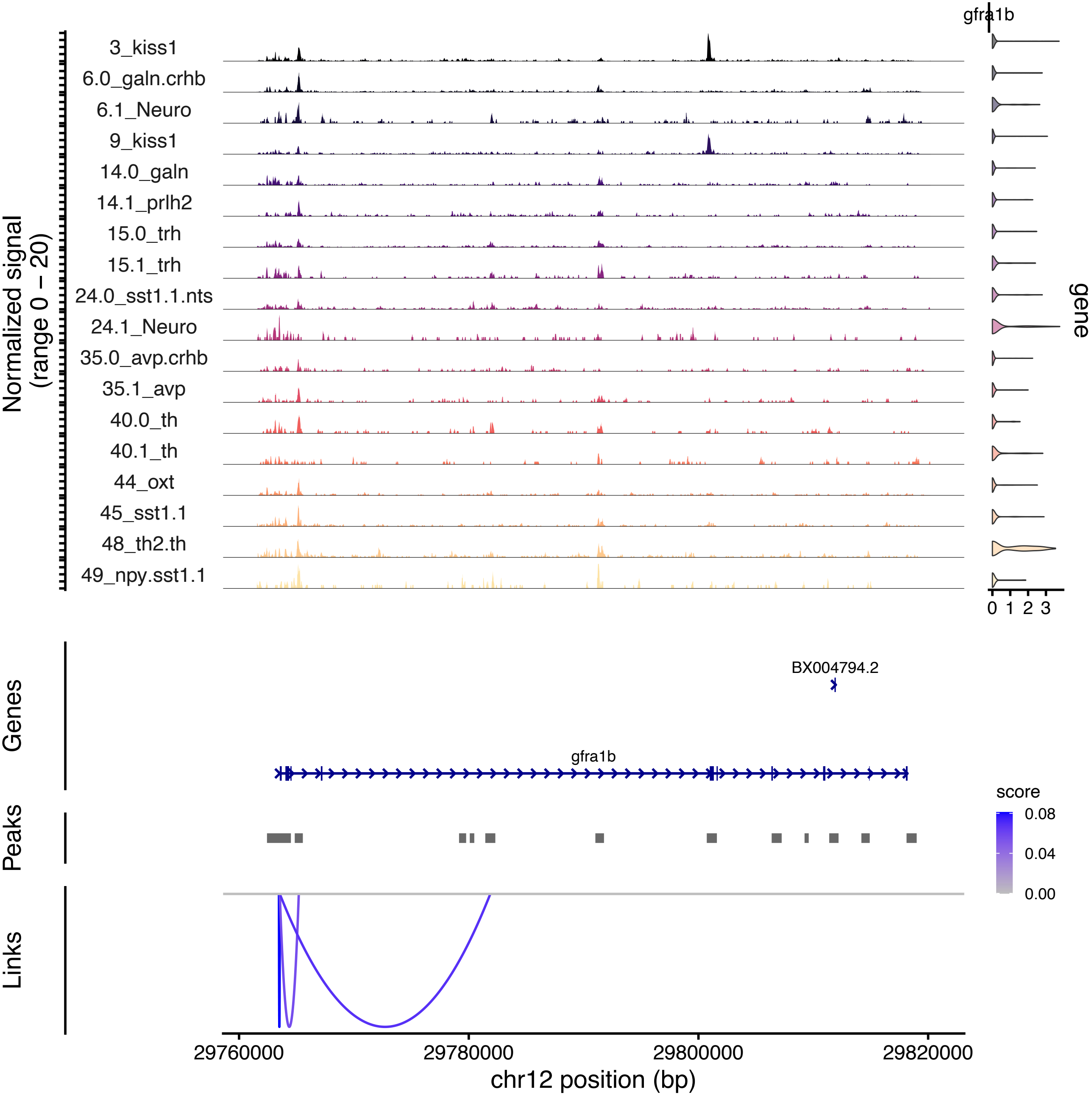

gfra1b
Normalized signal
(range 0 – 20)
3_kiss1
6.0_galn.crhb
6.1_Neuro
9_kiss1
14.0_galn
14.1_prlh2
15.0_trh
15.1_trh
24.0_sst1.1.nts
24.1_Neuro
35.0_avp.crhb
35.1_avp
40.0_th
40.1_th
44_oxt
45_sst1.1
48_th2.th
49_npy.sst1.1
gene
0 1 2 3
Genes
BX004794.2
gfra1b
Peaks
score
0.08
0.04
0.00
Links
29760000 29780000 29800000 29820000
chr12 position (bp)

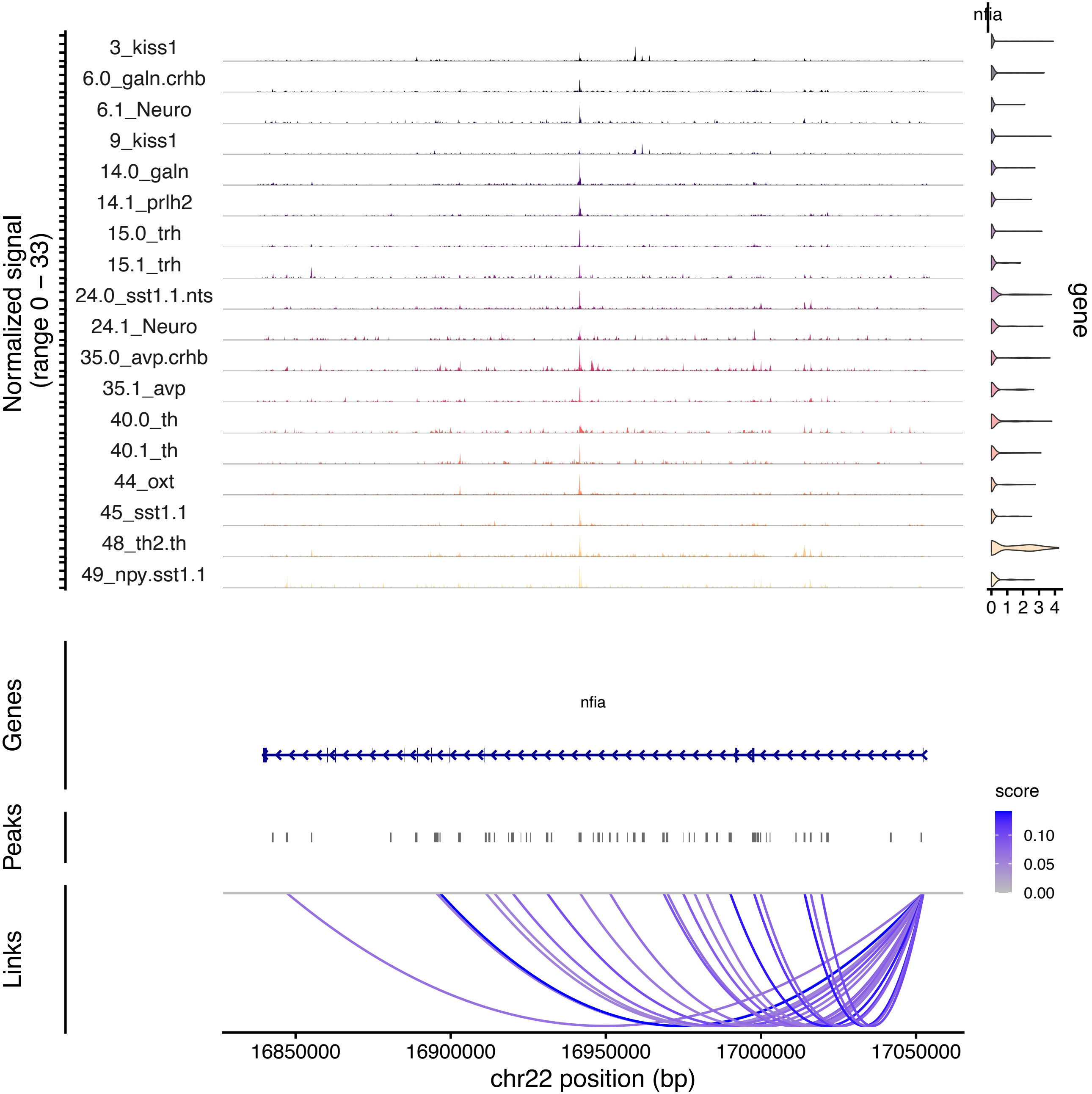

Normalized signal
(range 0 – 33)
3_kiss1
6.0_galn.crhb
6.1_Neuro
9_kiss1
14.0_galn
14.1_prlh2
15.0_trh
15.1_trh
24.0_sst1.1.nts
24.1_Neuro
35.0_avp.crhb
35.1_avp
40.0_th
40.1_th
44_oxt
45_sst1.1
48_th2.th
49_npy.sst1.1
nfia
gene
0 1 2 3 4
Genes
nfia
Peaks
Links
score
0.10
0.05
0.00
16850000
16900000
16950000
17000000
17050000
chr22 position (bp)

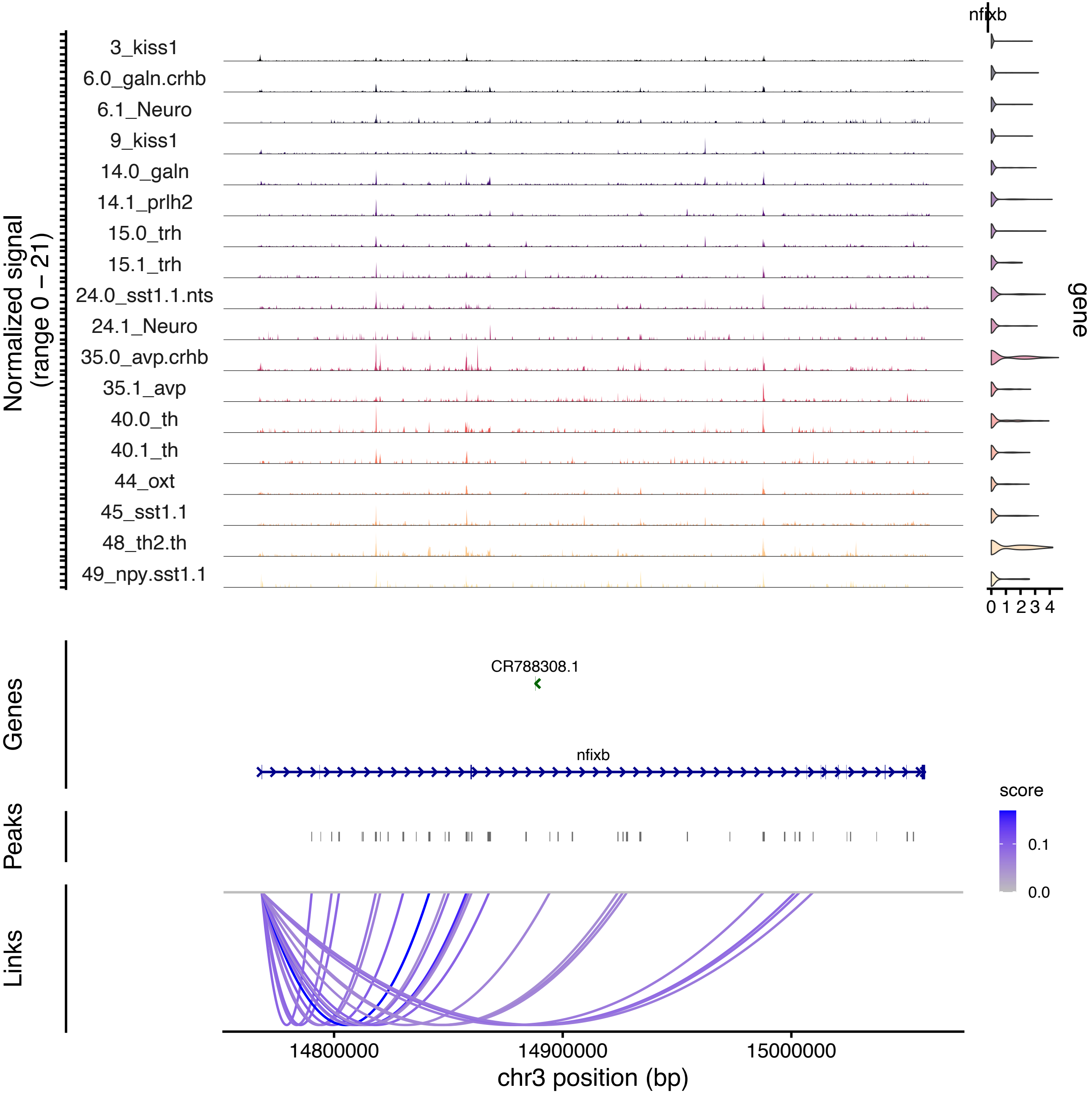

nfixb
Normalized signal
(range 0 – 21)
3_kiss1
6.0_galn.crhb
6.1_Neuro
9_kiss1
14.0_galn
14.1_prlh2
15.0_trh
15.1_trh
24.0_sst1.1.nts
24.1_Neuro
35.0_avp.crhb
35.1_avp
40.0_th
40.1_th
44_oxt
45_sst1.1
48_th2.th
49_npy.sst1.1
gene
0 1 2 3 4
Genes
CR788308.1
nfixb
Peaks
score
0.1
0.0
Links
14800000
14900000
15000000
chr3 position (bp)

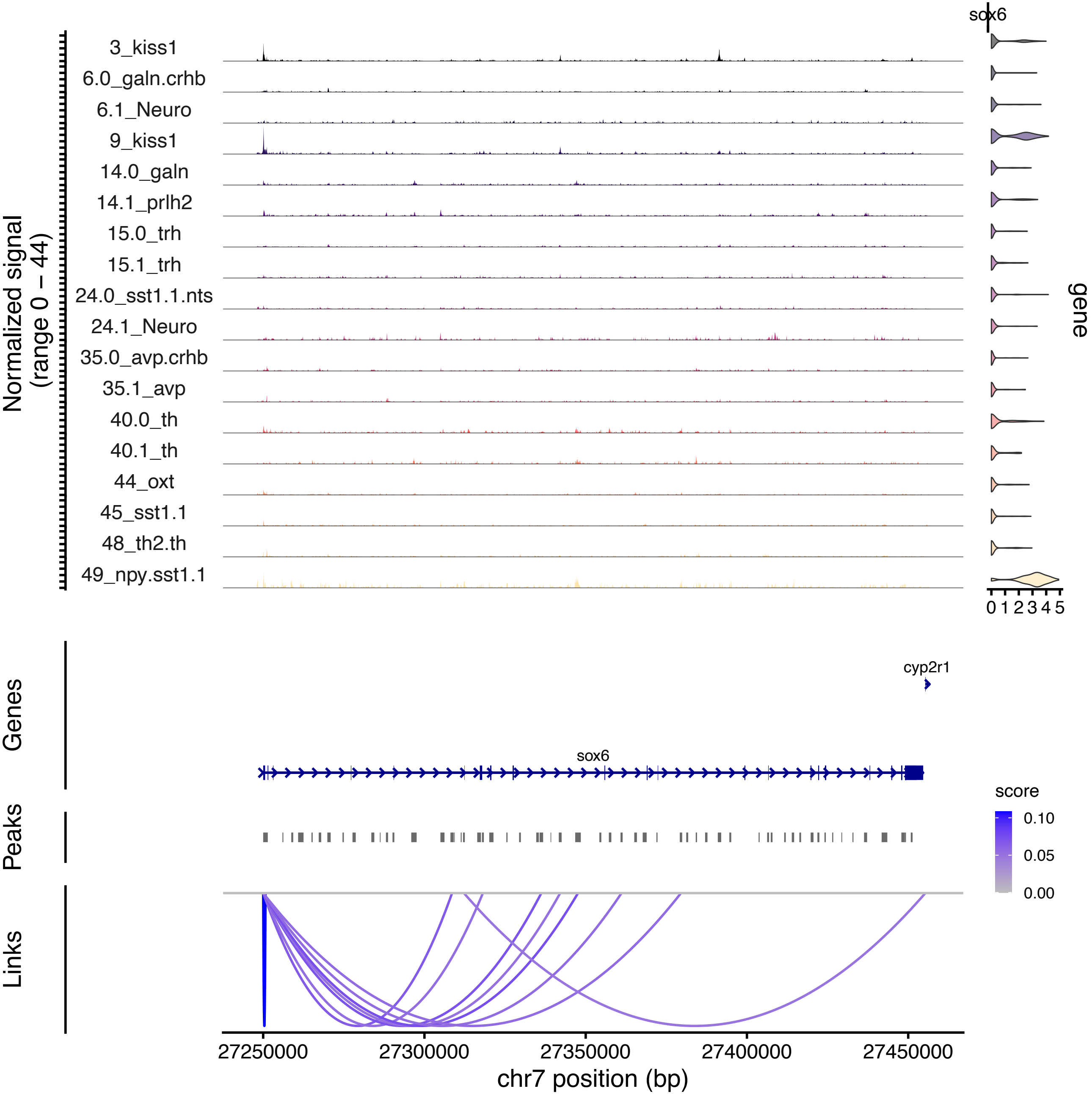

Normalized signal
(range 0 – 44)
3_kiss1
6.0_galn.crhb
6.1_Neuro
9_kiss1
14.0_galn
14.1_prlh2
15.0_trh
15.1_trh
24.0_sst1.1.nts
24.1_Neuro
35.0_avp.crhb
35.1_avp
40.0_th
40.1_th
44_oxt
45_sst1.1
48_th2.th
49_npy.sst1.1
sox6
gene
0 1 2 3 4 5
Genes
cyp2r1
sox6
Peaks
Links
score
0.10
0.05
0.00
27250000 27300000 27350000 27400000 27450000
chr7 position (bp)

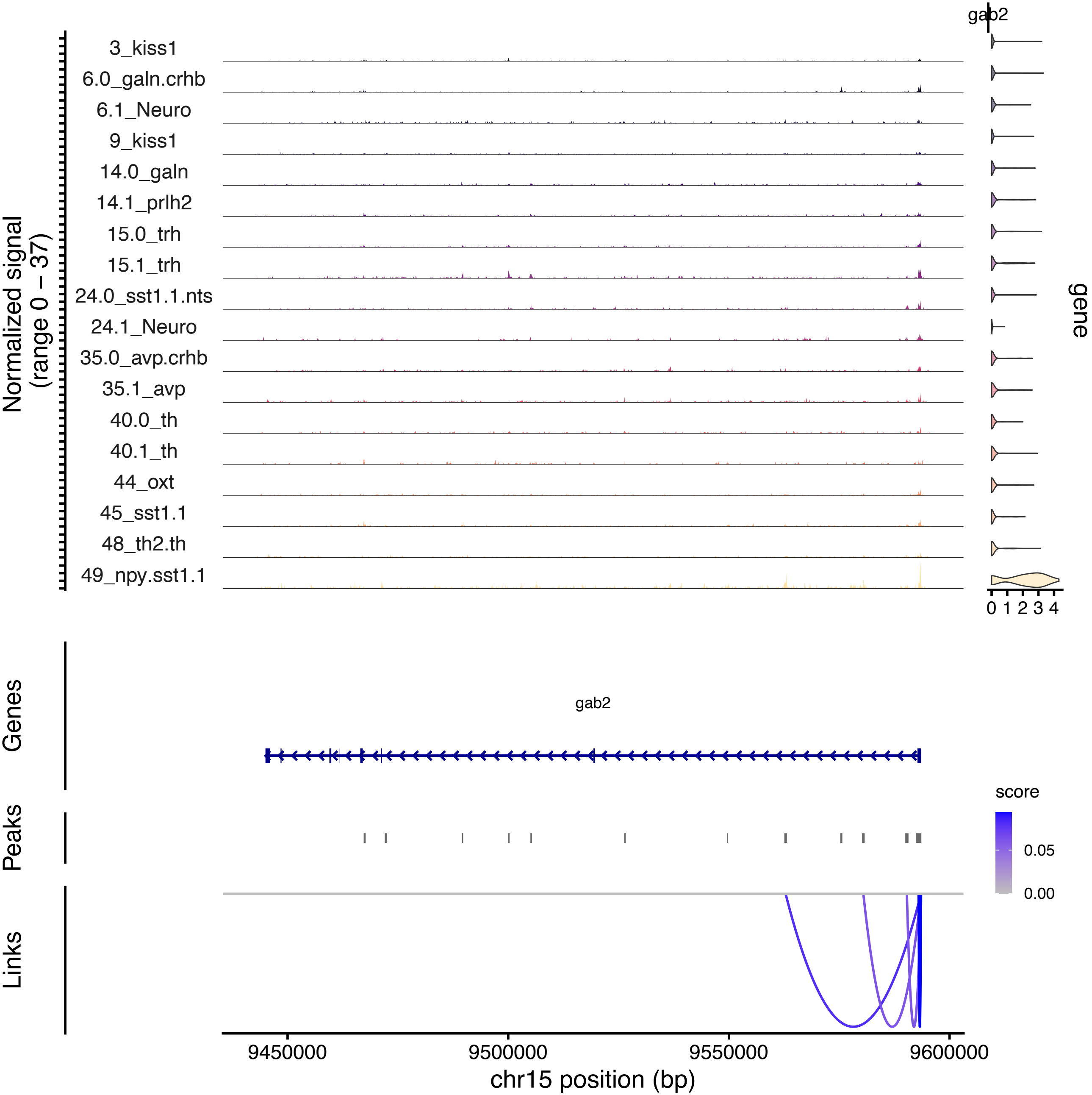

gab2
Normalized signal
(range 0 – 37)
3_kiss1
6.0_galn.crhb
6.1_Neuro
9_kiss1
14.0_galn
14.1_prlh2
15.0_trh
15.1_trh
24.0_sst1.1.nts
24.1_Neuro
35.0_avp.crhb
35.1_avp
40.0_th
40.1_th
44_oxt
45_sst1.1
48_th2.th
49_npy.sst1.1
gene
0 1 2 3 4
Genes
gab2
Peaks
score
0.05
0.00
Links
9450000 9500000 9550000 9600000
chr15 position (bp)

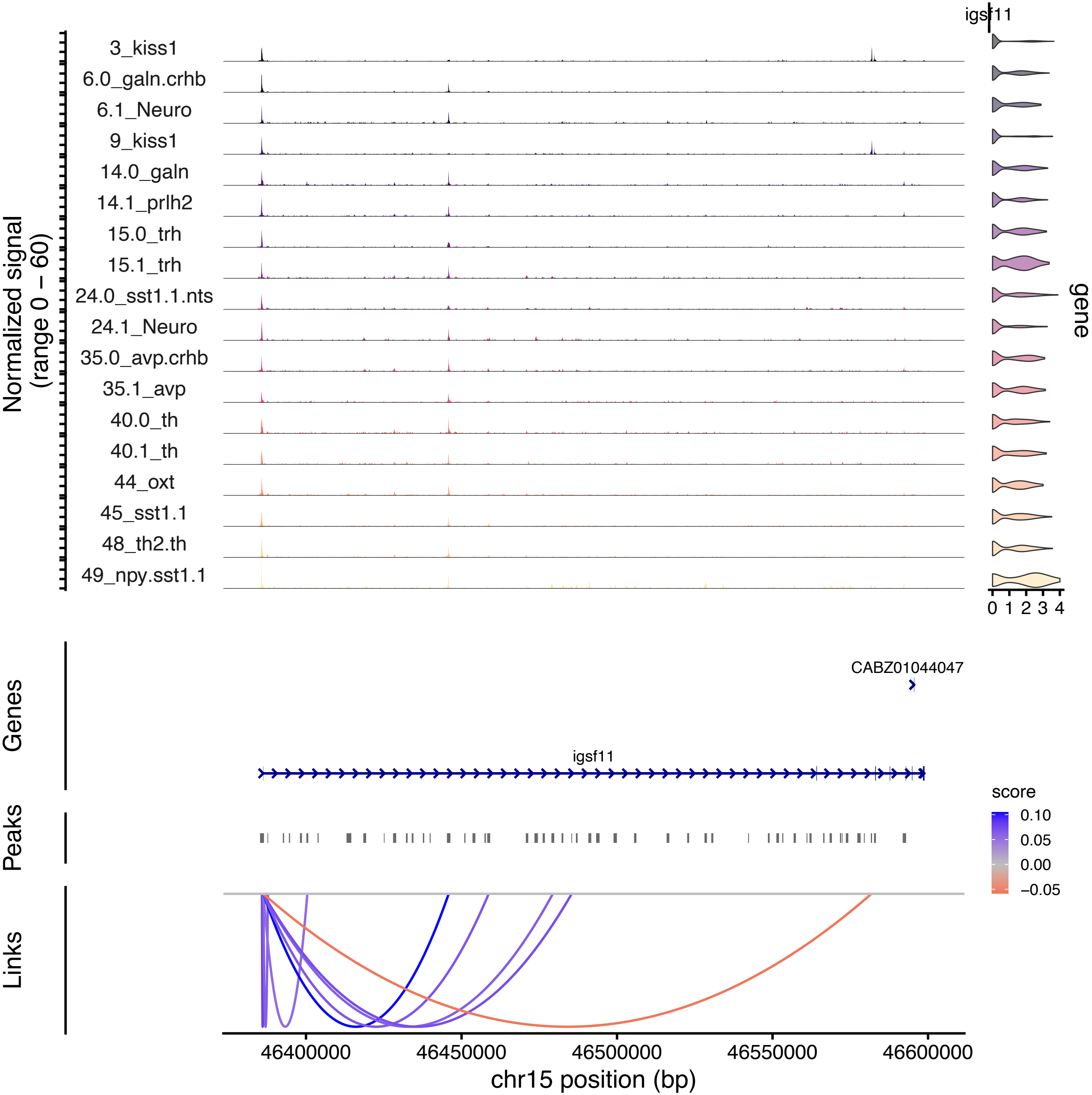

Normalized signal
(range 0 – 60)
3_kiss1
6.0_galn.crhb
6.1_Neuro
9_kiss1
14.0_galn
14.1_prlh2
15.0_trh
15.1_trh
24.0_sst1.1.nts
24.1_Neuro
35.0_avp.crhb
35.1_avp
40.0_th
40.1_th
44_oxt
45_sst1.1
48_th2.th
49_npy.sst1.1
igsf11
gene
0 1 2 3 4
Genes
CABZ01044047
igsf11
Peaks
Links
score
0.10
0.05
0.00
−0.05
46400000
46450000
46500000
46550000
46600000
chr15 position (bp)

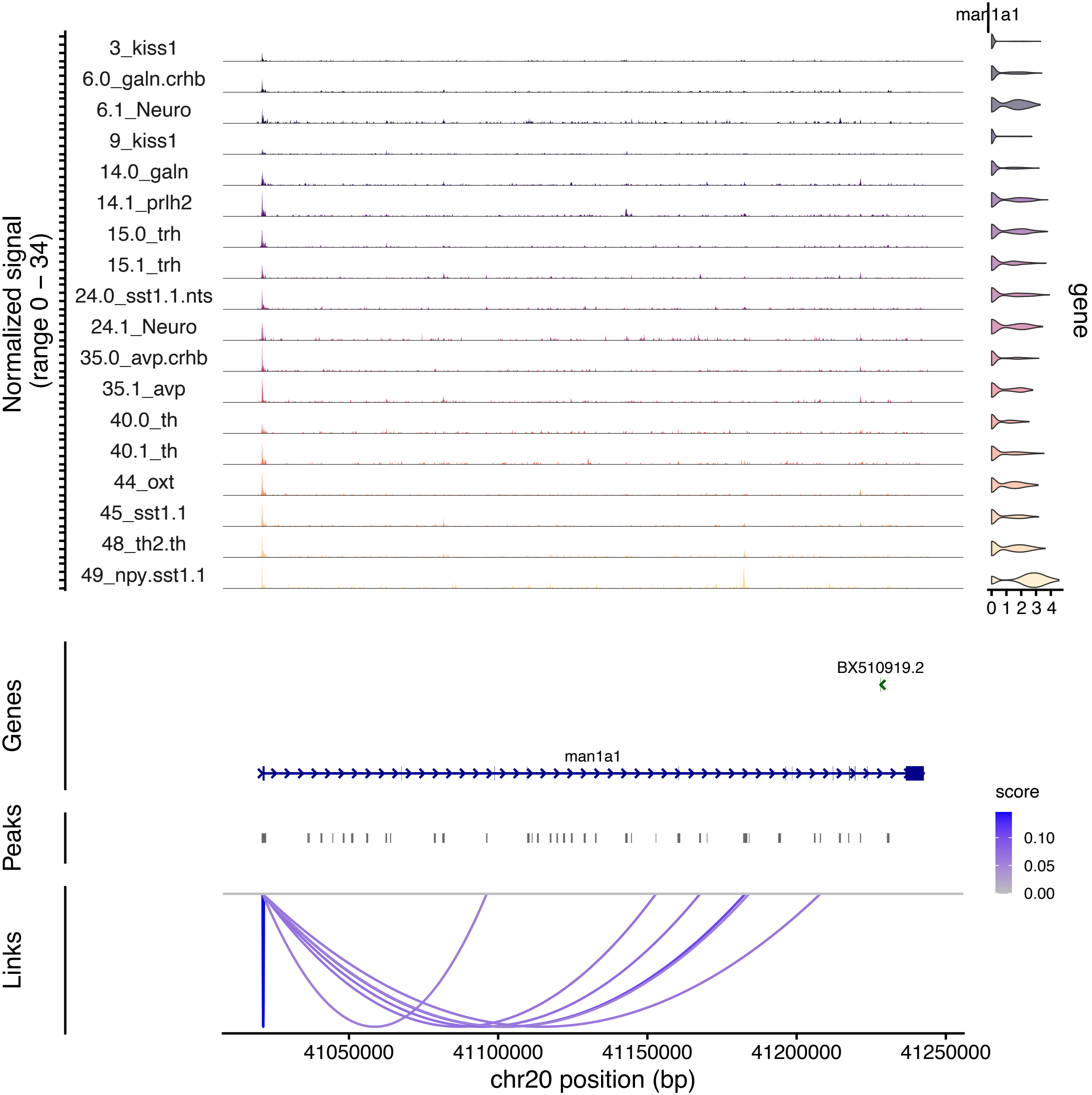

man1a1
Normalized signal (range 0 – 34)
3_kiss1
6.0_galn.crhb
6.1_Neuro
9_kiss1
14.0_galn
14.1_prlh2
15.0_trh
15.1_trh
24.0_sst1.1.nts
24.1_Neuro
35.0_avp.crhb
35.1_avp
40.0_th
40.1_th
44_oxt
45_sst1.1
48_th2.th
49_npy.sst1.1
gene
0 1 2 3 4
Genes
BX510919.2
man1a1
Peaks
score
0.10
0.05
0.00
Links
41050000 41100000 41150000 41200000 41250000
chr20 position (bp)

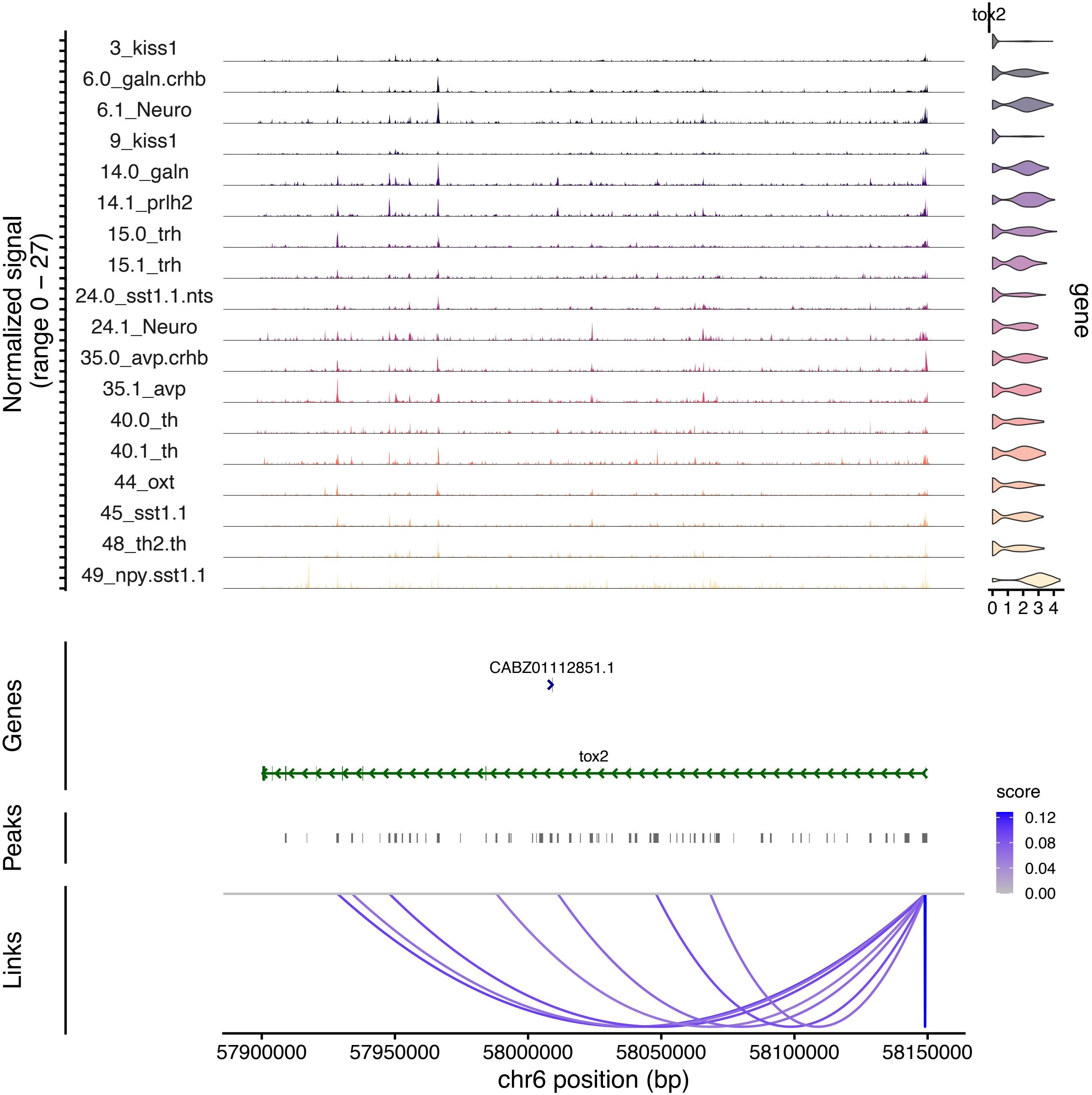

Normalized signal
(range 0 – 27)
3_kiss1
6.0_galn.crhb
6.1_Neuro
9_kiss1
14.0_galn
14.1_prlh2
15.0_trh
15.1_trh
24.0_sst1.1.nts
24.1_Neuro
35.0_avp.crhb
35.1_avp
40.0_th
40.1_th
44_oxt
45_sst1.1
48_th2.th
49_npy.sst1.1
tox2
gene
0 1 2 3 4
Genes
CABZ01112851.1
tox2
Peaks
Links
score
0.12
0.08
0.04
0.00
57900000
57950000
58000000
58050000
58100000
58150000
chr6 position (bp)

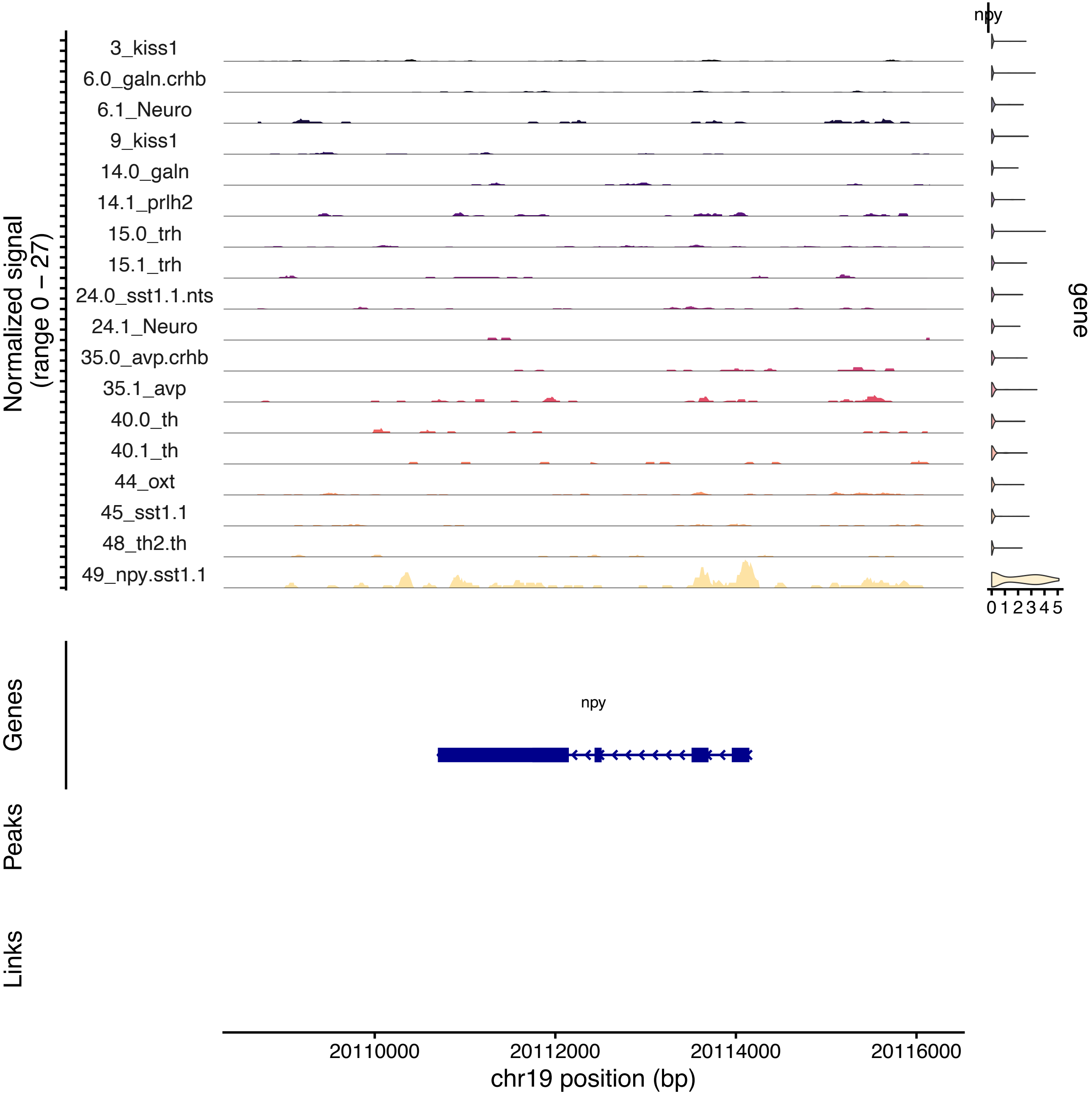

npy
Normalized signal
(range 0 – 27)
3_kiss1
6.0_galn.crhb
6.1_Neuro
9_kiss1
14.0_galn
14.1_prlh2
15.0_trh
15.1_trh
24.0_sst1.1.nts
24.1_Neuro
35.0_avp.crhb
35.1_avp
40.0_th
40.1_th
44_oxt
45_sst1.1
48_th2.th
49_npy.sst1.1
gene
0 1 2 3 4 5
Genes
npy
Peaks
Links
20110000 20112000 20114000 20116000
chr19 position (bp)

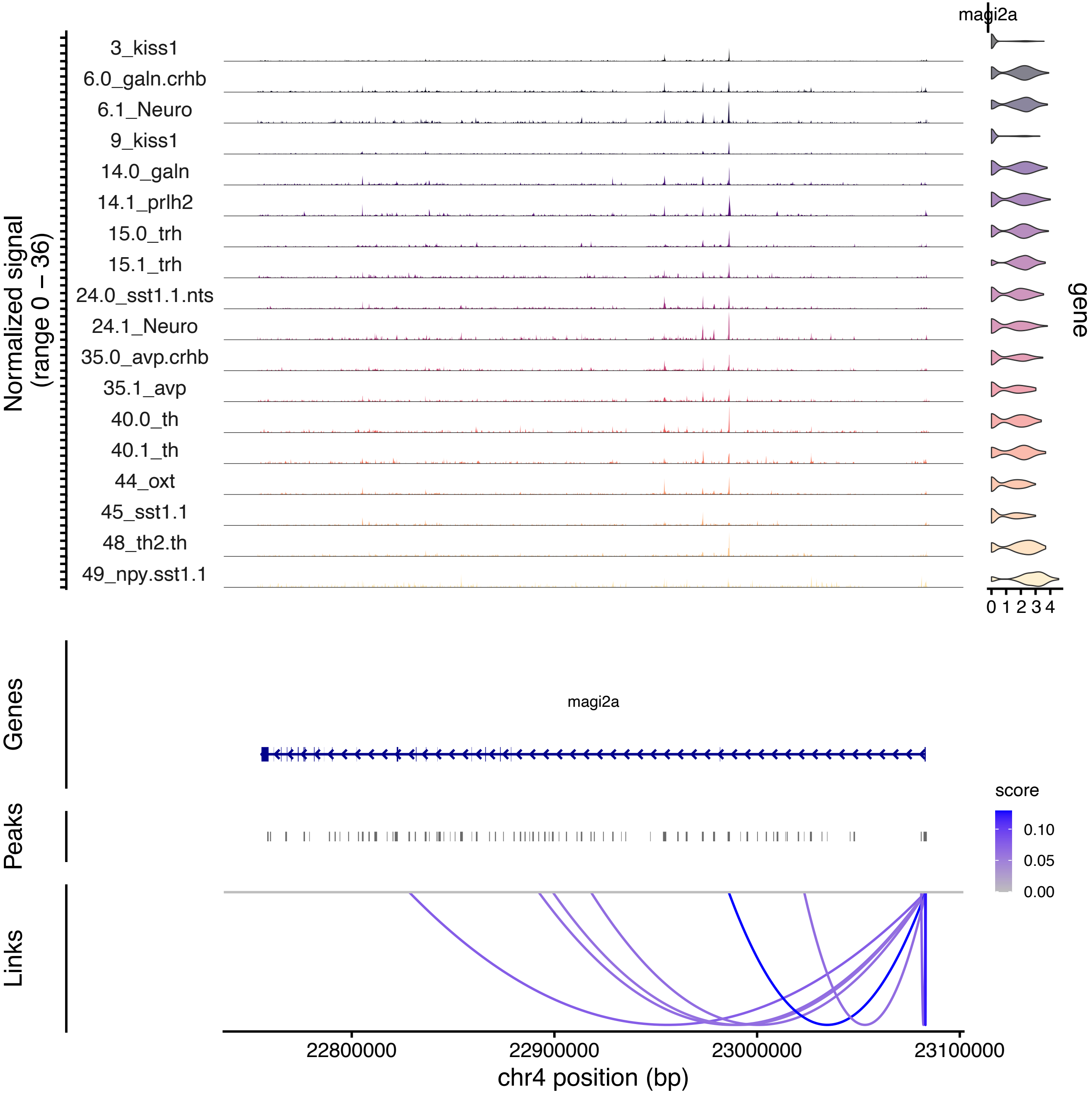

magi2a
Normalized signal
(range 0 – 36)
3_kiss1
6.0_galn.crhb
6.1_Neuro
9_kiss1
14.0_galn
14.1_prlh2
15.0_trh
15.1_trh
24.0_sst1.1.nts
24.1_Neuro
35.0_avp.crhb
35.1_avp
40.0_th
40.1_th
44_oxt
45_sst1.1
48_th2.th
49_npy.sst1.1
gene
0 1 2 3 4
Genes
magi2a
Peaks
Links
score
0.10
0.05
0.00
22800000
22900000
23000000
23100000
chr4 position (bp)

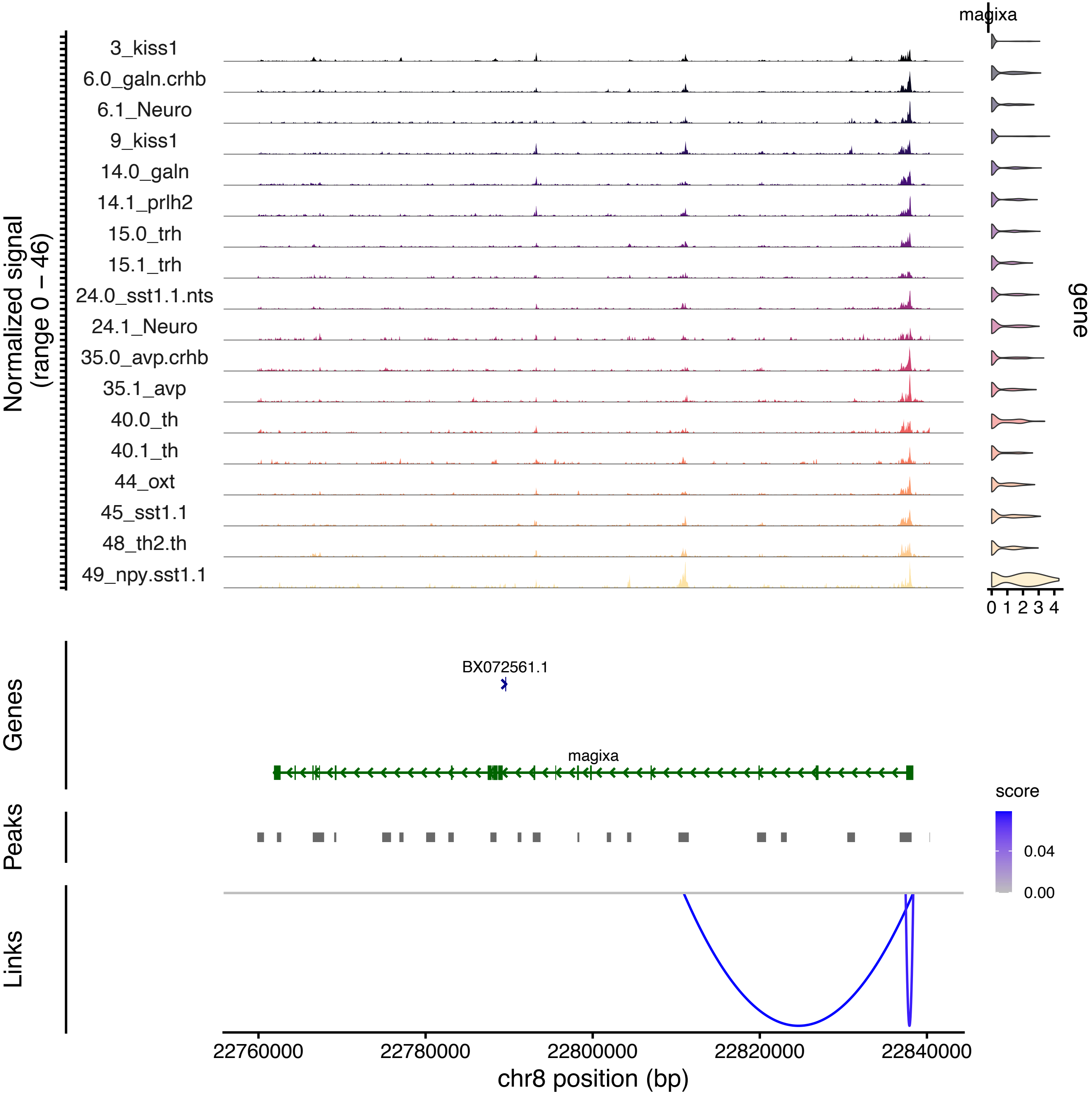

magixa
Normalized signal
(range 0 – 46)
3_kiss1
6.0_galn.crhb
6.1_Neuro
9_kiss1
14.0_galn
14.1_prlh2
15.0_trh
15.1_trh
24.0_sst1.1.nts
24.1_Neuro
35.0_avp.crhb
35.1_avp
40.0_th
40.1_th
44_oxt
45_sst1.1
48_th2.th
49_npy.sst1.1
gene
0 1 2 3 4
Genes
BX072561.1
magixa
Peaks
score
0.04
0.00
Links
22760000
22780000
22800000
22820000
22840000
chr8 position (bp)

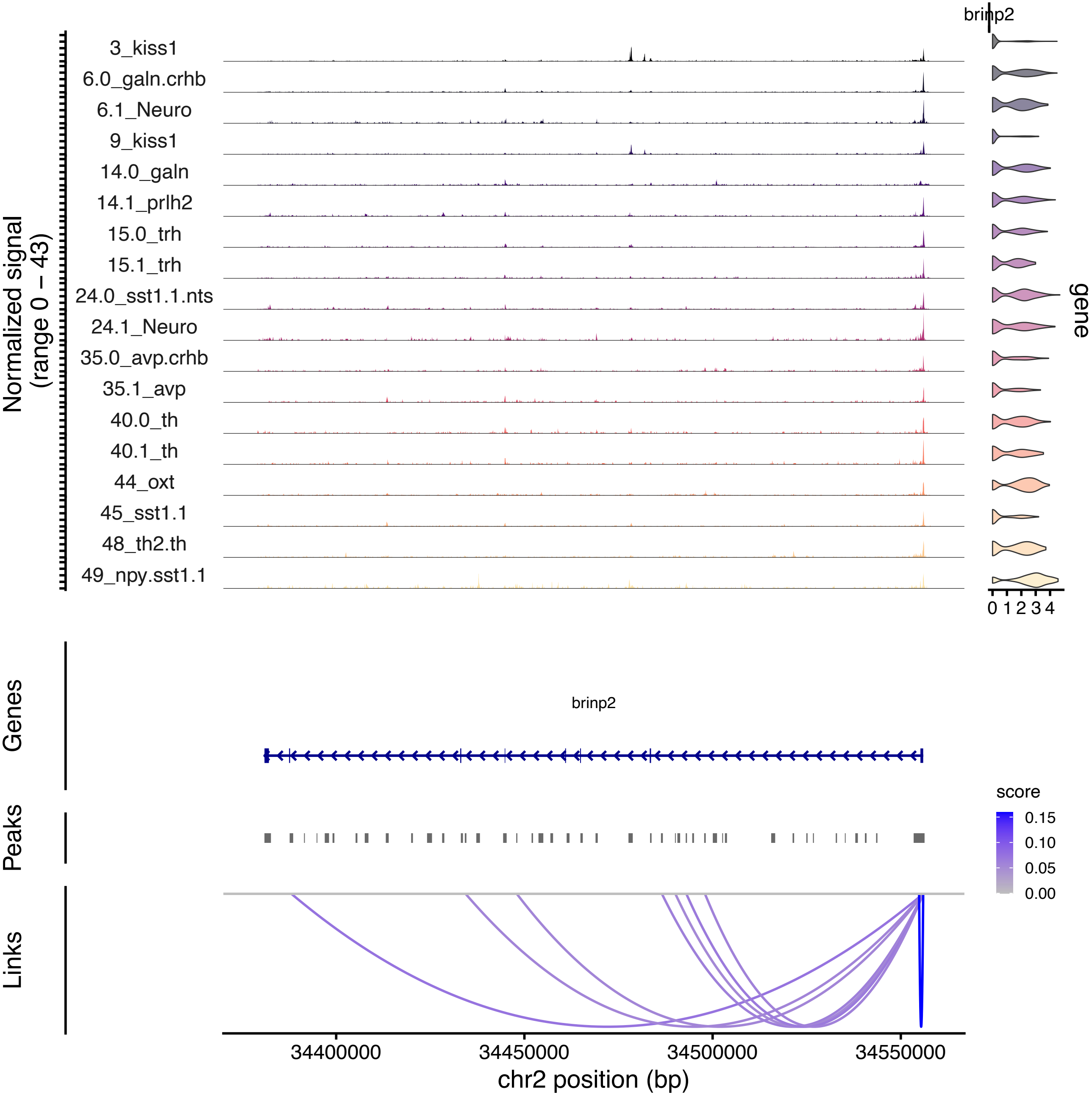

brinp2
Normalized signal
(range 0 – 43)
3_kiss1
6.0_galn.crhb
6.1_Neuro
9_kiss1
14.0_galn
14.1_prlh2
15.0_trh
15.1_trh
24.0_sst1.1.nts
24.1_Neuro
35.0_avp.crhb
35.1_avp
40.0_th
40.1_th
44_oxt
45_sst1.1
48_th2.th
49_npy.sst1.1
gene
0 1 2 3 4
Genes
brinp2
Peaks
score
0.15
0.10
0.05
0.00
Links
34400000
34450000
34500000
34550000
chr2 position (bp)

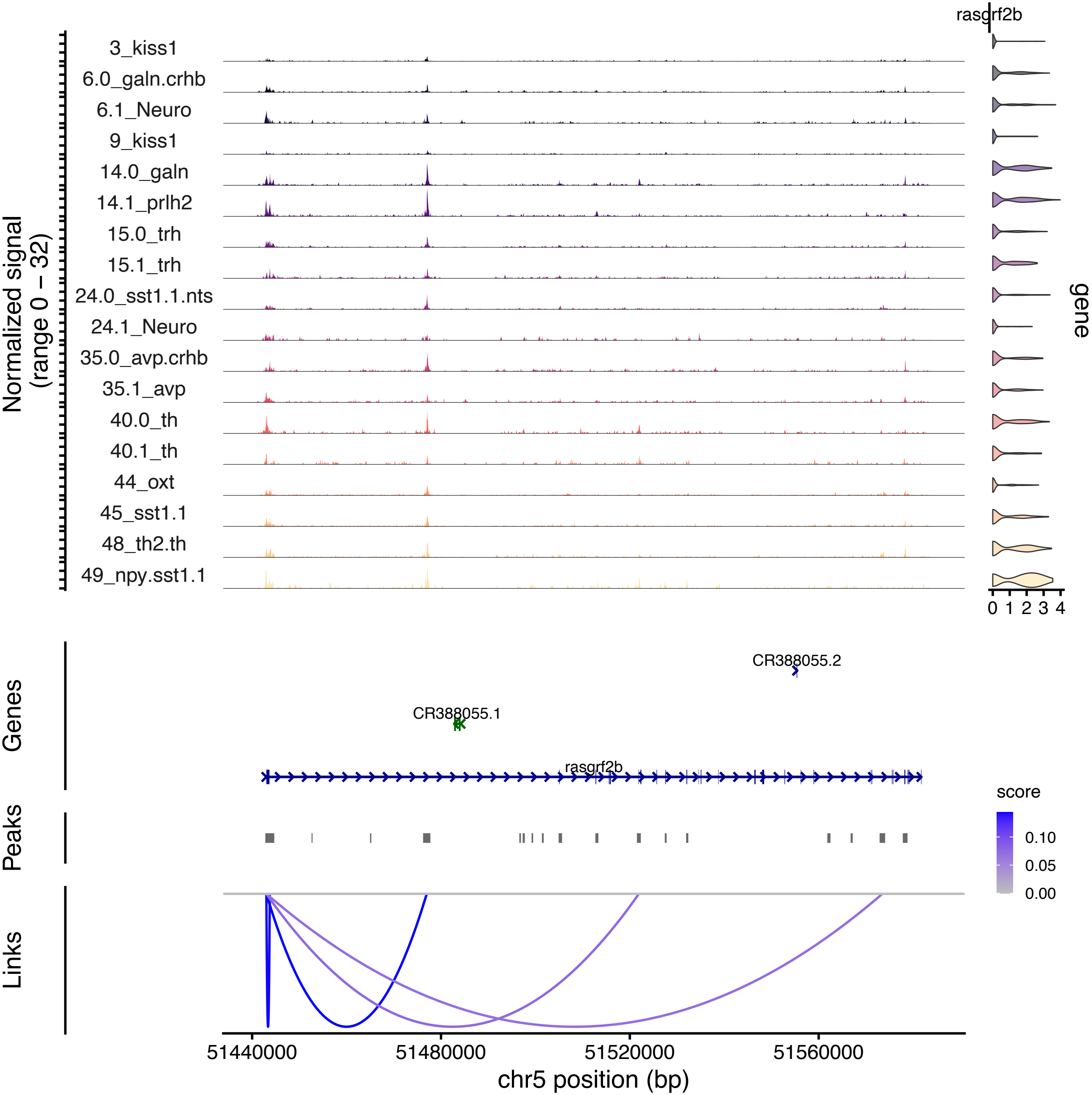

rasgrf2b
Normalized signal
(range 0 – 32)
3_kiss1
6.0_galn.crhb
6.1_Neuro
9_kiss1
14.0_galn
14.1_prlh2
15.0_trh
15.1_trh
24.0_sst1.1.nts
24.1_Neuro
35.0_avp.crhb
35.1_avp
40.0_th
40.1_th
44_oxt
45_sst1.1
48_th2.th
49_npy.sst1.1
gene
0 1 2 3 4
Genes
CR388055.2
CR388055.1
rasgrf2b
Peaks
score
0.10
0.05
0.00
Links
51440000 51480000 51520000 51560000
chr5 position (bp)
