## Supplementary material for "Developmental glucocorticoid excess latently sensitises preoptic neuroendocrine subpopulations to acute stress in adulthood": Supplementary_Data_3_WGCNA_modules.pdf

WGCNA modules

Choi et al. Developmental glucocorticoid excess latently sensitises preoptic neuroendocrine

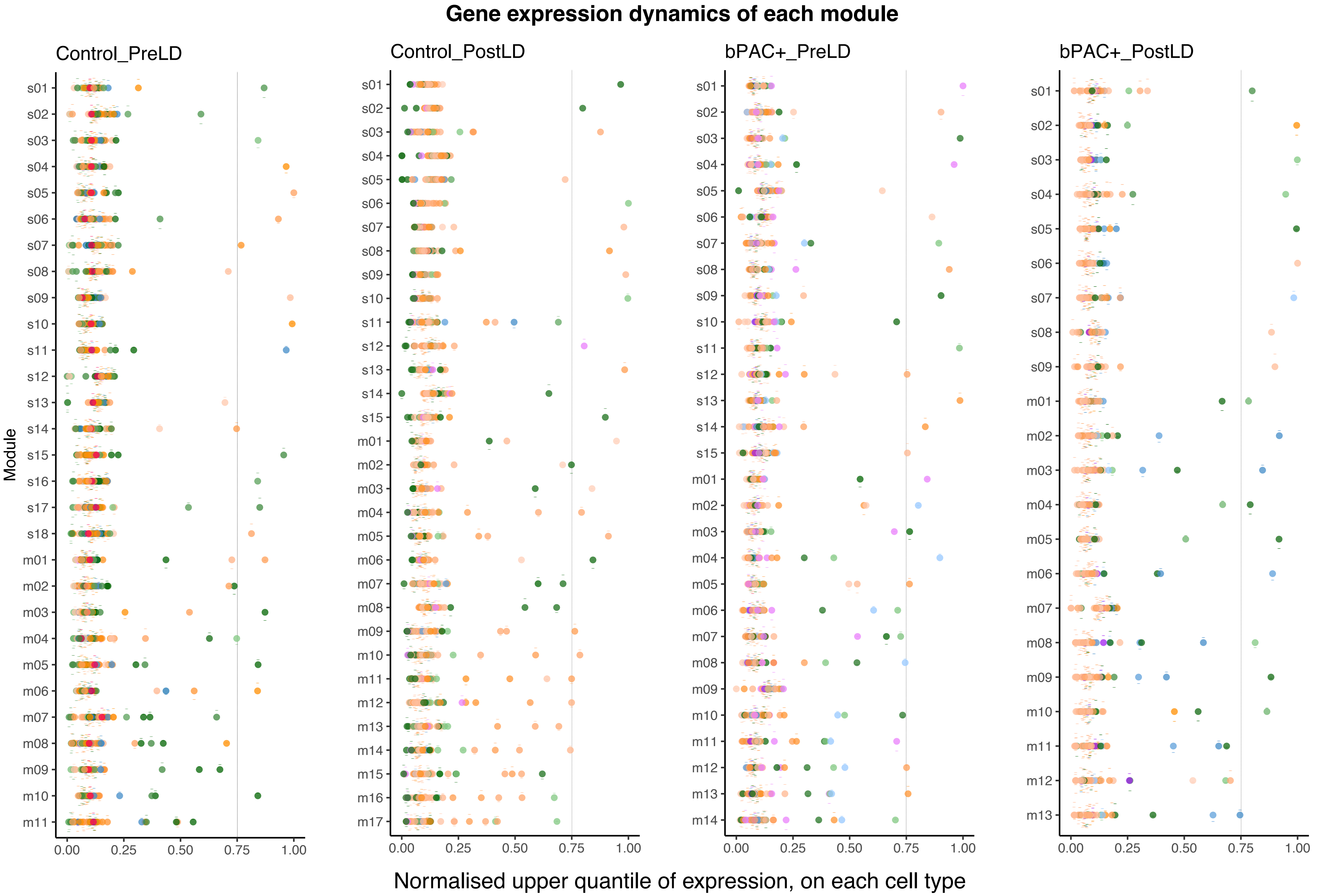

Gene expression dynamics of each module
Control_PreLD
s01
s02
s03
s04
s05
s06
s07
s08
s09
s10
s11
s12
s13
s14
s15
s16
s17
s18
m01
m02
m03
m04
m05
m06
m07
m08
m09
m10
m11
0.00
0.25
0.50
0.75
1.00
Control_PostLD
s01
s02
s03
s04
s05
s06
s07
s08
s09
s10
s11
s12
s13
s14
s15
m01
m02
m03
m04
m05
m06
m07
m08
m09
m10
m11
m12
m13
m14
m15
m16
m17
0.00
0.25
0.50
0.75
1.00
bPAC+_PreLD
s01
s02
s03
s04
s05
s06
s07
s08
s09
s10
s11
s12
s13
s14
s15
m01
m02
m03
m04
m05
m06
m07
m08
m09
m10
m11
m12
m13
m14
0.00
0.25
0.50
0.75
1.00
bPAC+_PostLD
s01
s02
s03
s04
s05
s06
s07
s08
s09
m01
m02
m03
m04
m05
m06
m07
m08
m09
m10
m11
m12
m13
0.00
0.25
0.50
0.75
1.00
Module
Normalised upper quantile of expression, on each cell type

### cont_pre_Module s01; ngenes: 113

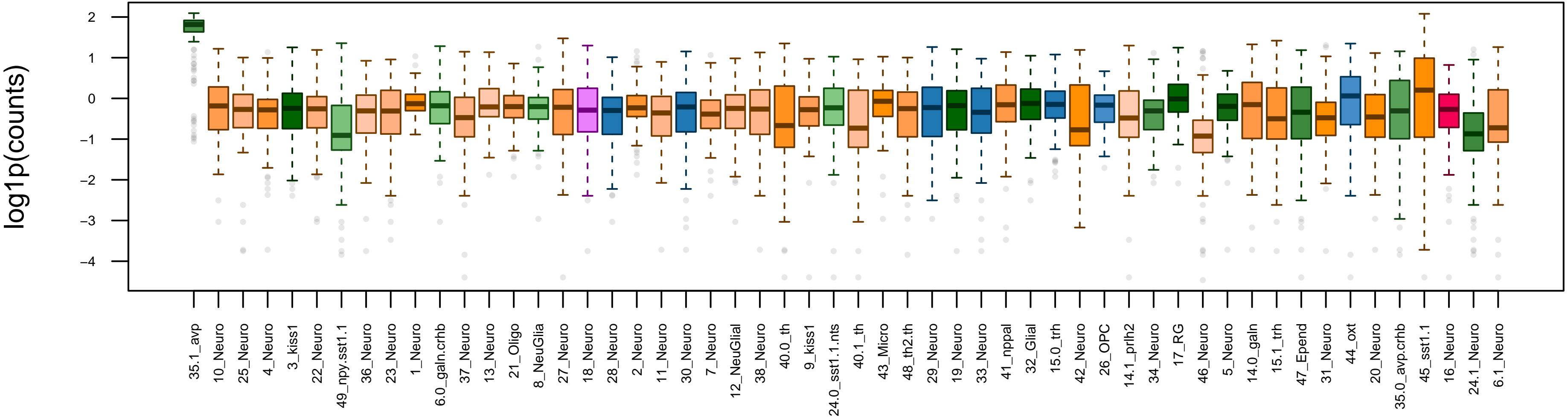

### cont_pre_Module s02; ngenes: 409

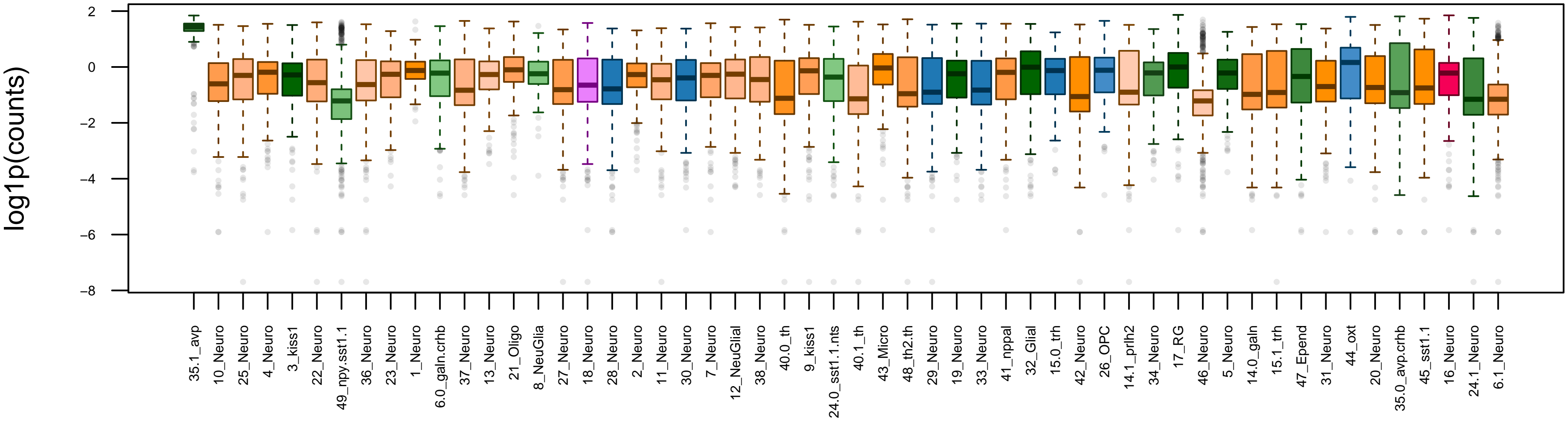

### cont_pre_Module s03; ngenes: 108

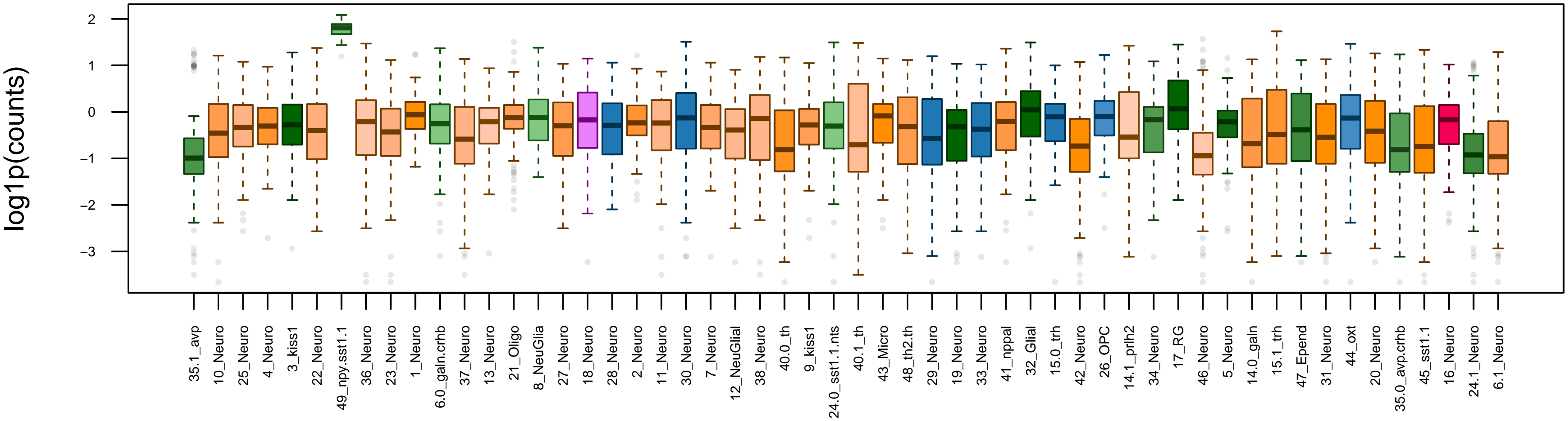

### cont_pre_Module s04; ngenes: 62

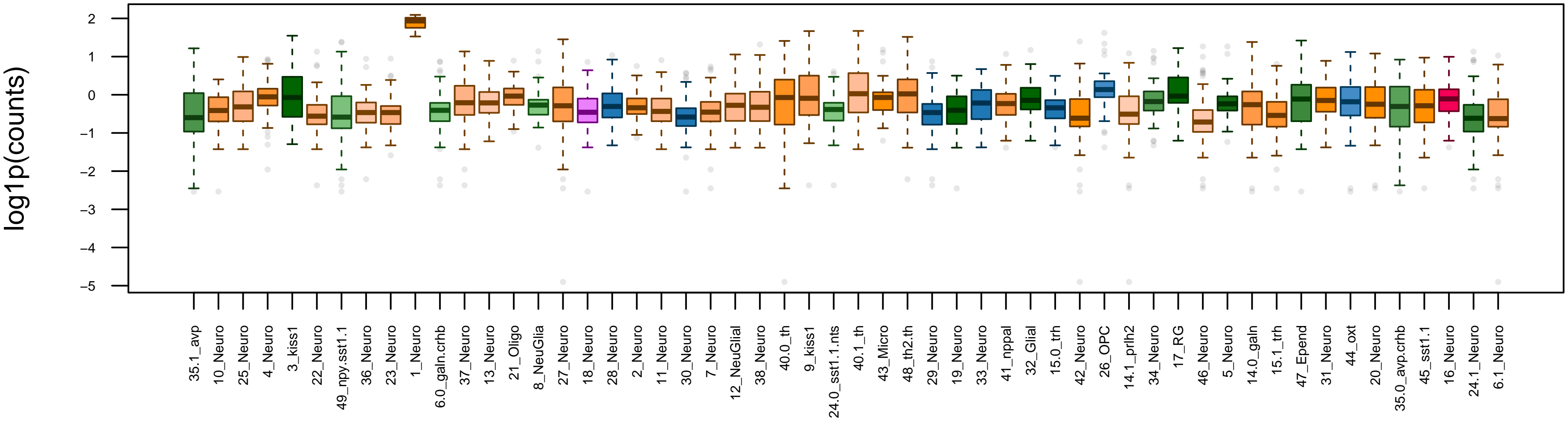

### cont_pre_Module s05; ngenes: 97

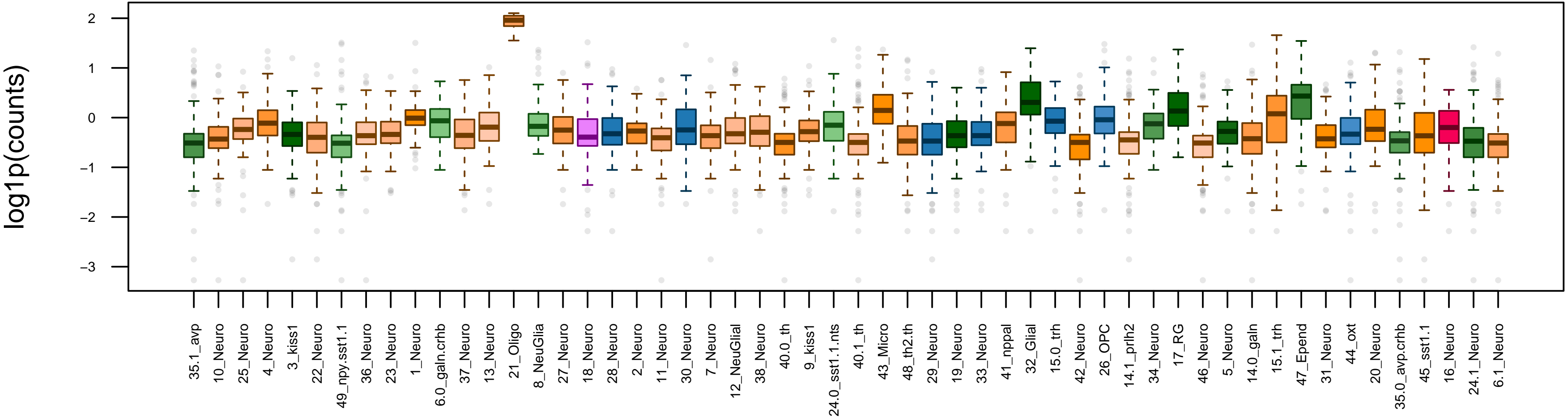

### cont_pre_Module s06; ngenes: 48

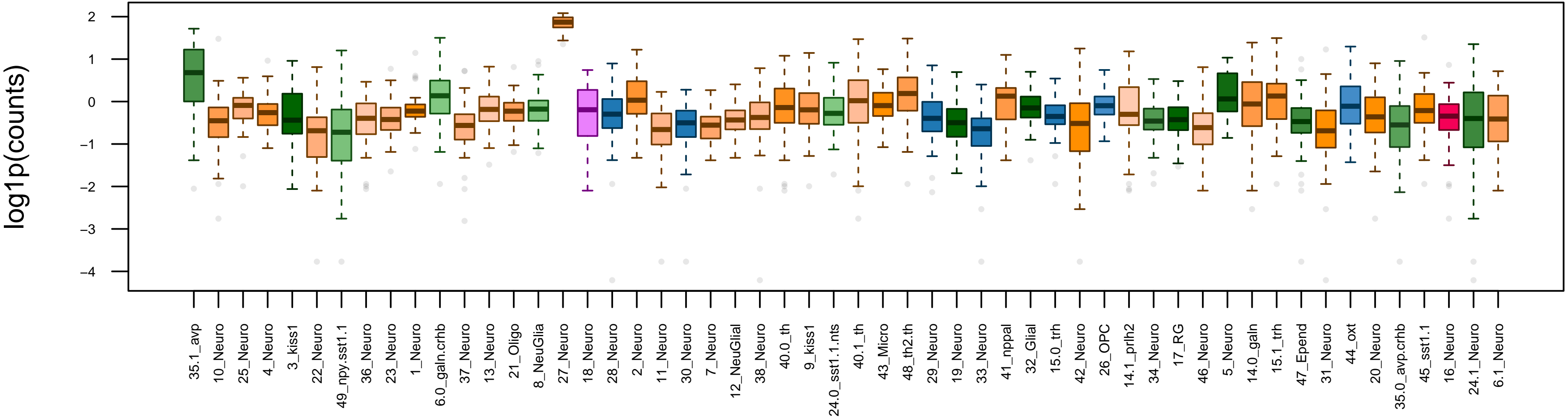

### cont_pre_Module s07; ngenes: 64

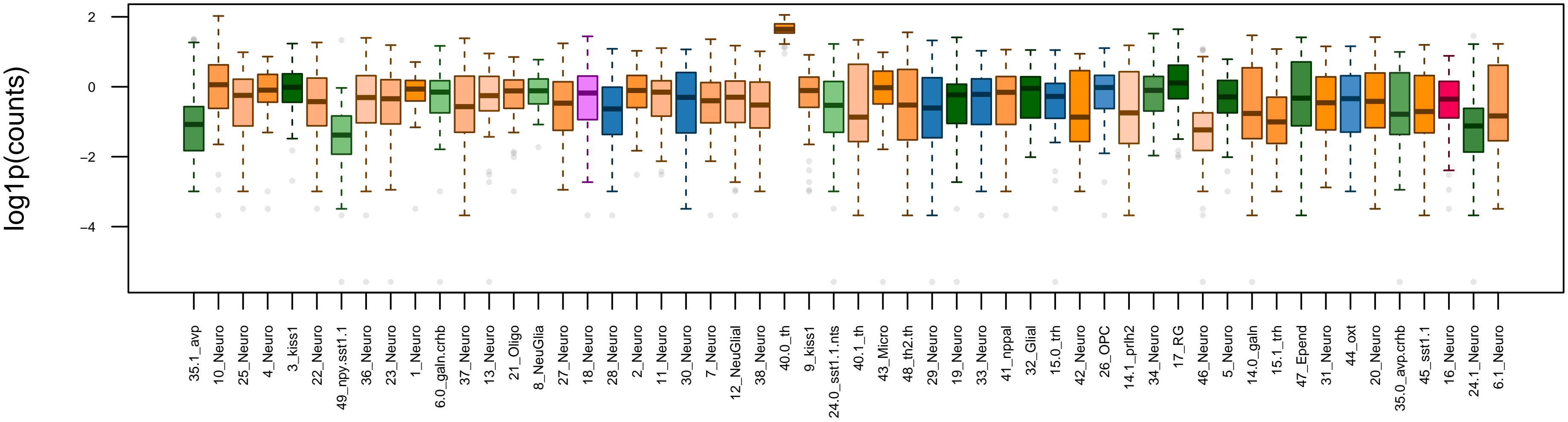

### cont_pre_Module s08; ngenes: 75

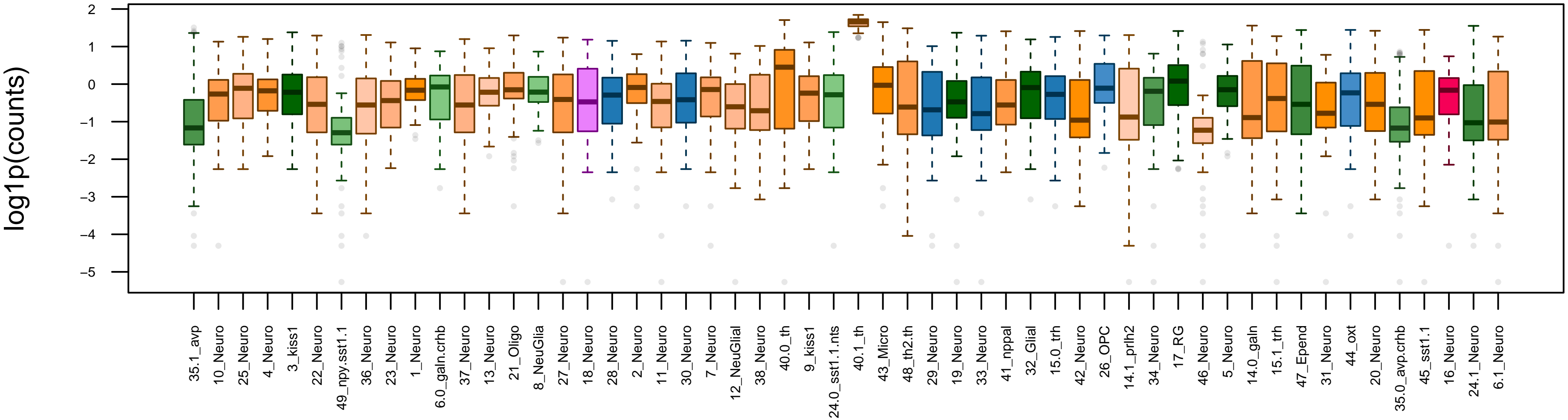

### cont_pre_Module s09; ngenes: 31

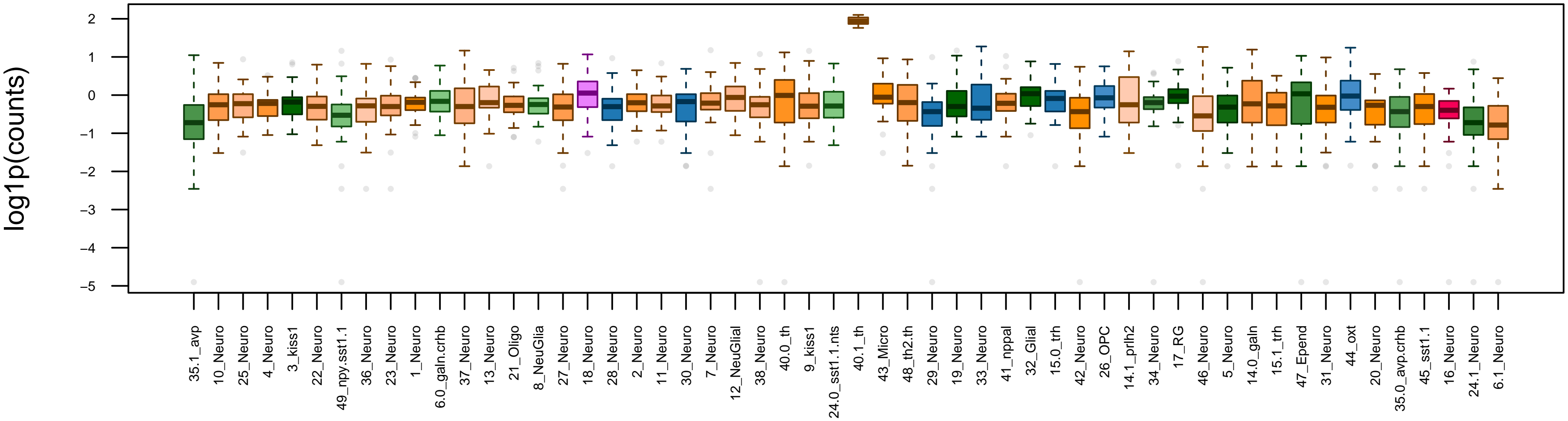

### cont_pre_Module s10; ngenes: 293

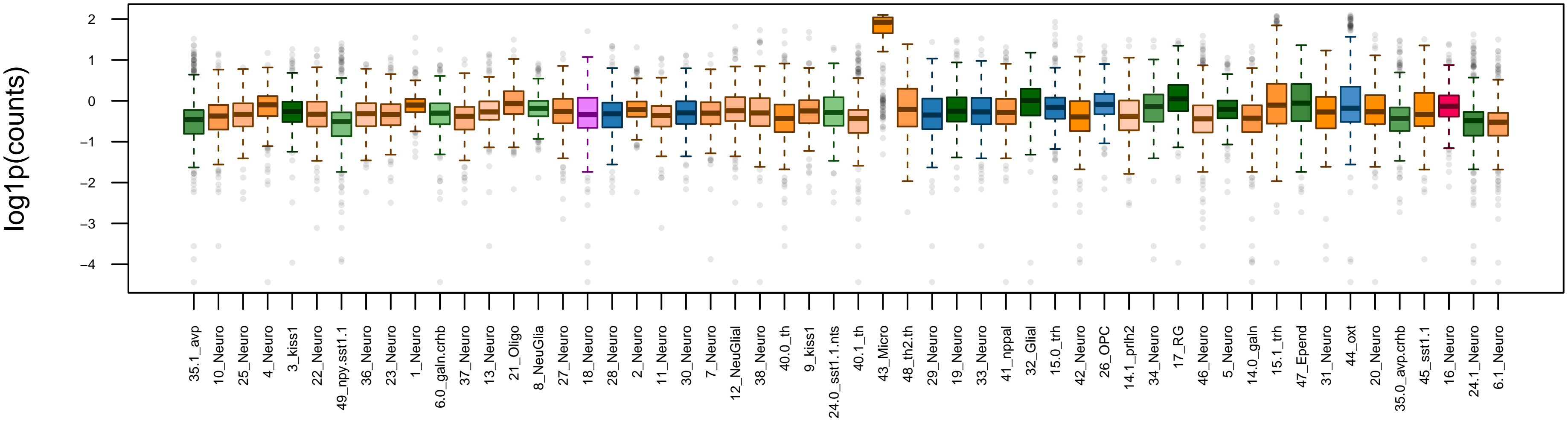

### cont_pre_Module s11; ngenes: 77

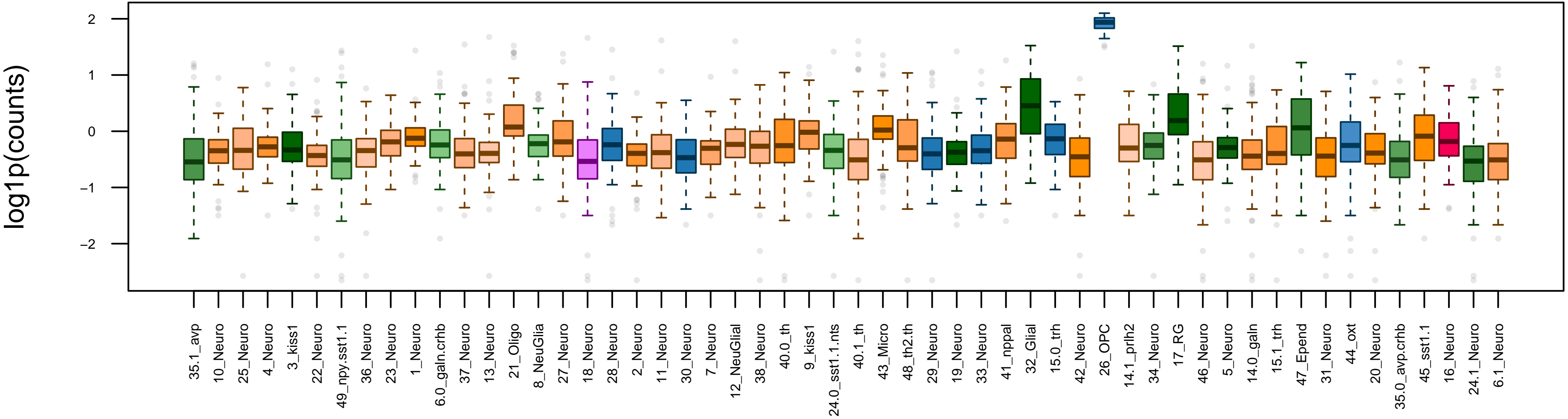

### cont_pre_Module s12; ngenes: 2214

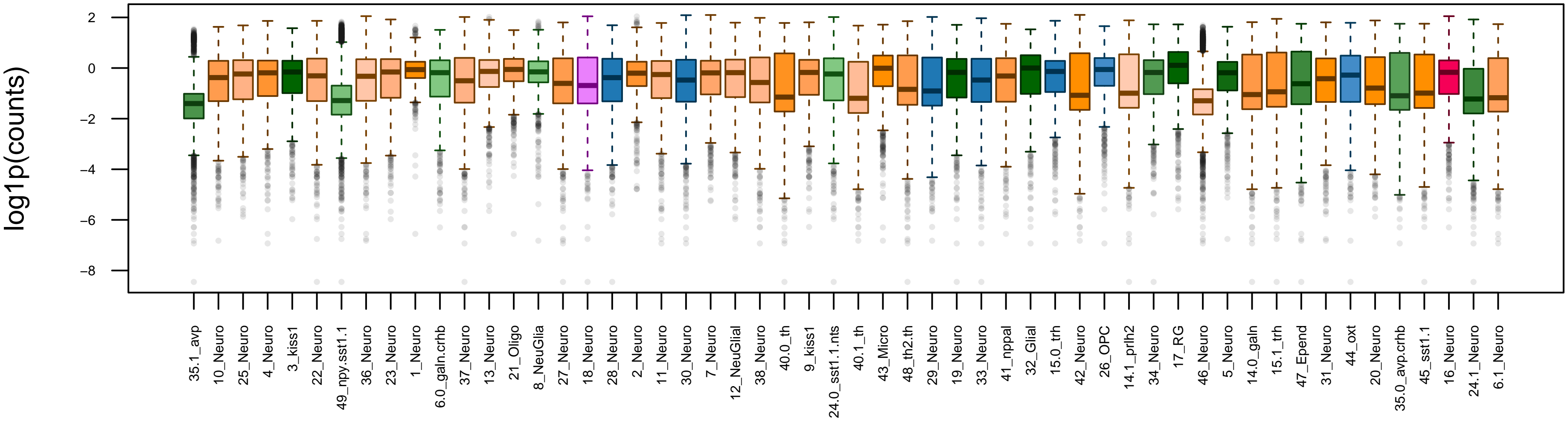

### cont_pre_Module s13; ngenes: 196

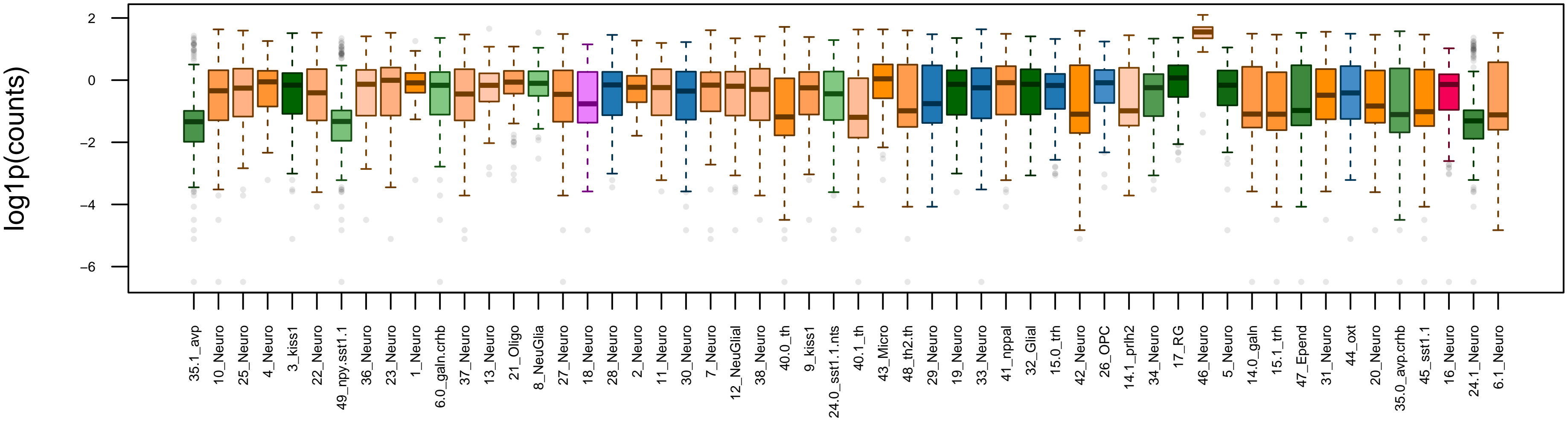

### cont_pre_Module s14; ngenes: 61

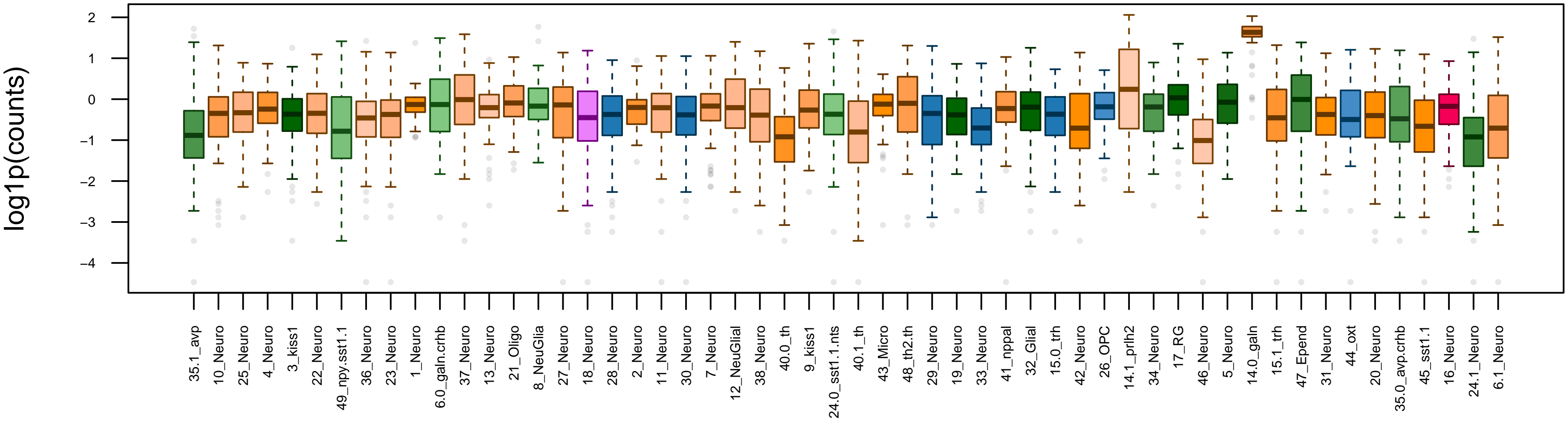

### cont_pre_Module s15; ngenes: 189

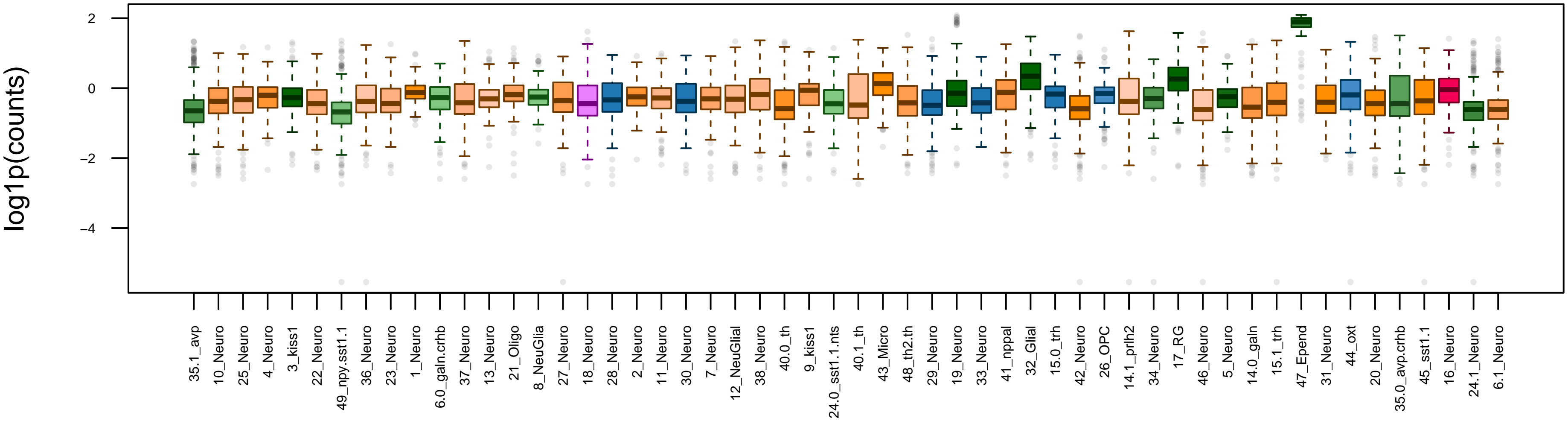

### cont_pre_Module s16; ngenes: 52

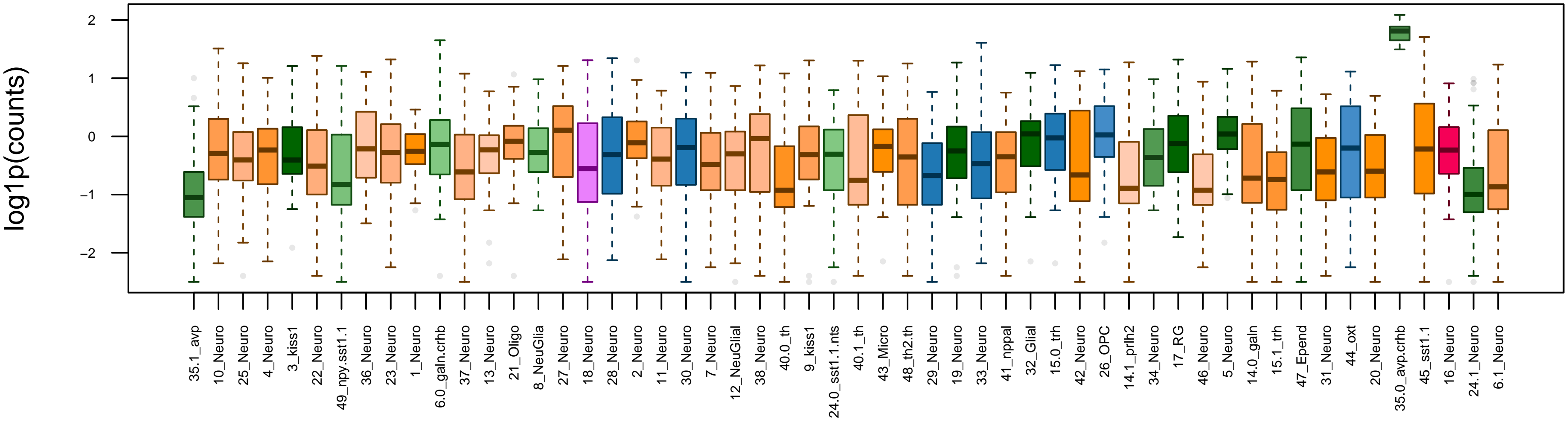

### cont_pre_Module s17; ngenes: 44

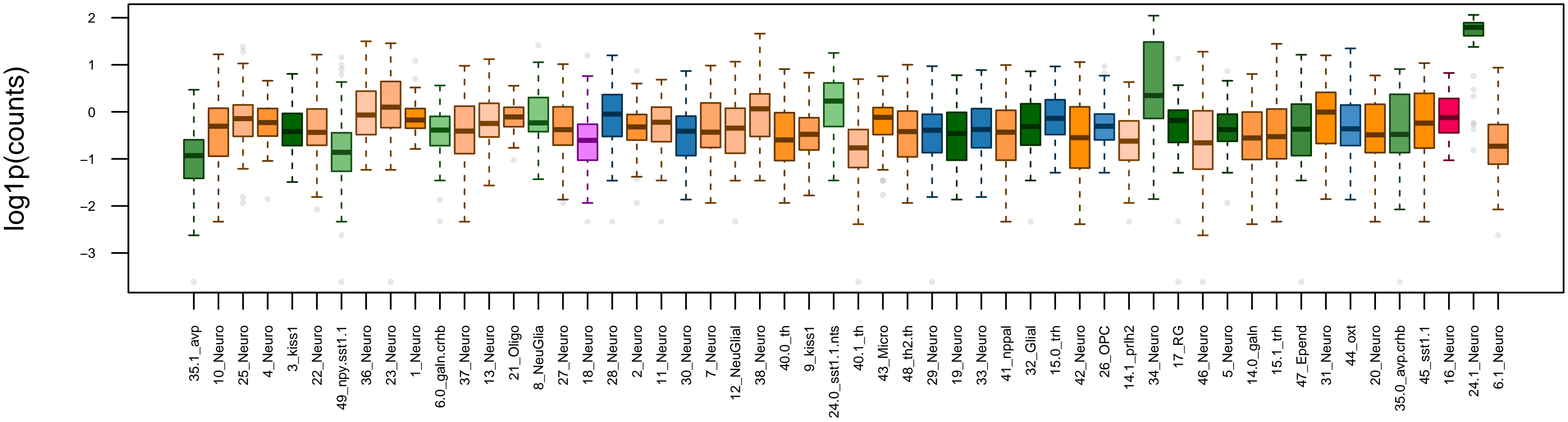

### cont_pre_Module s18; ngenes: 53

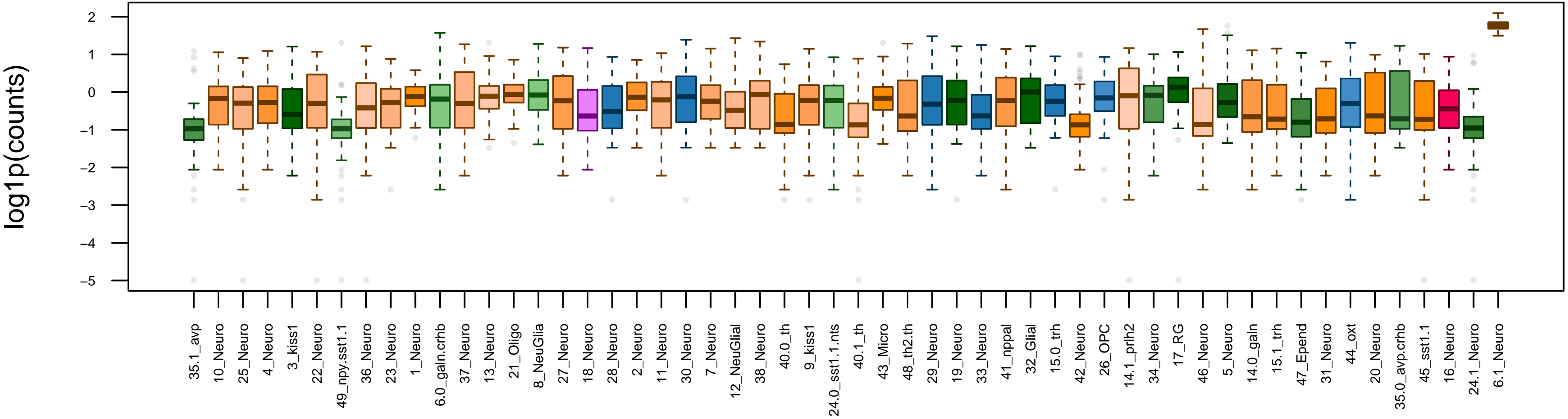

### cont_pre_Module m01; ngenes: 61

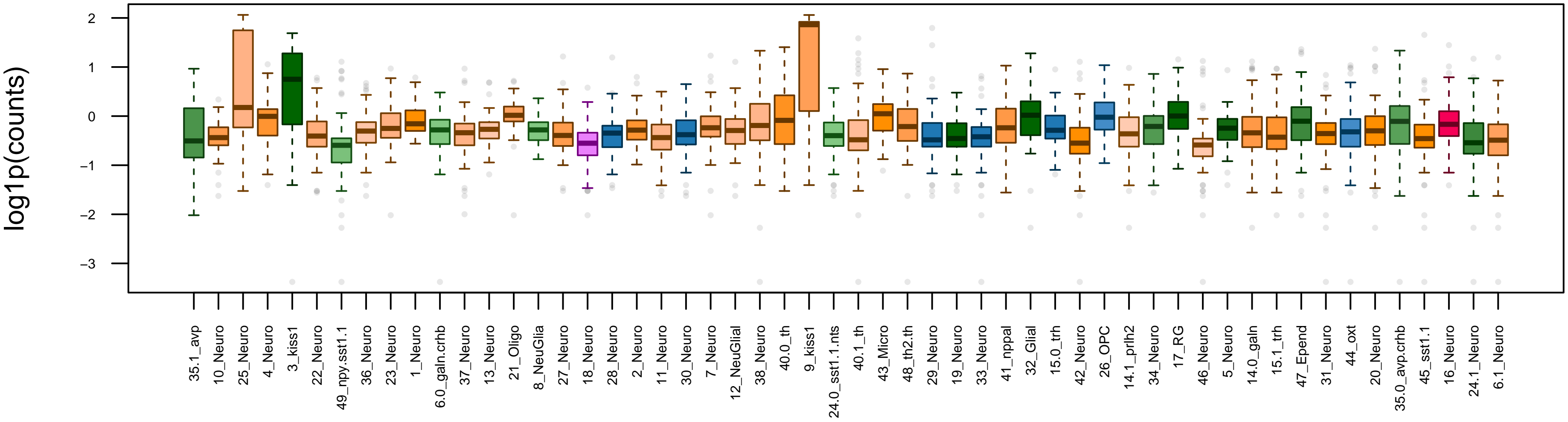

### cont_pre_Module m02; ngenes: 83

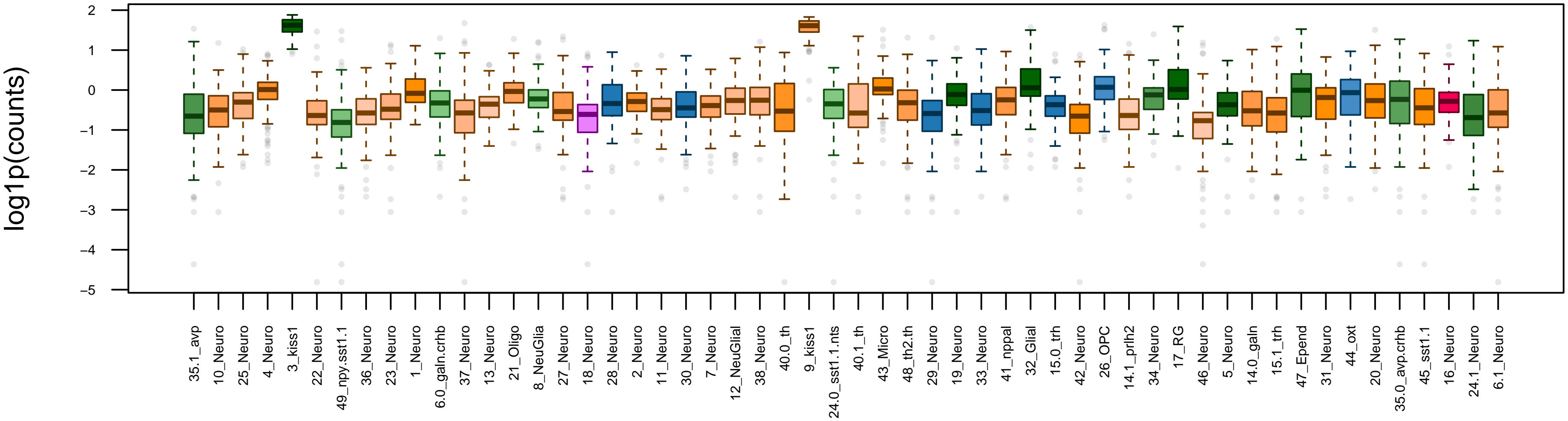

### cont_pre_Module m03; ngenes: 79

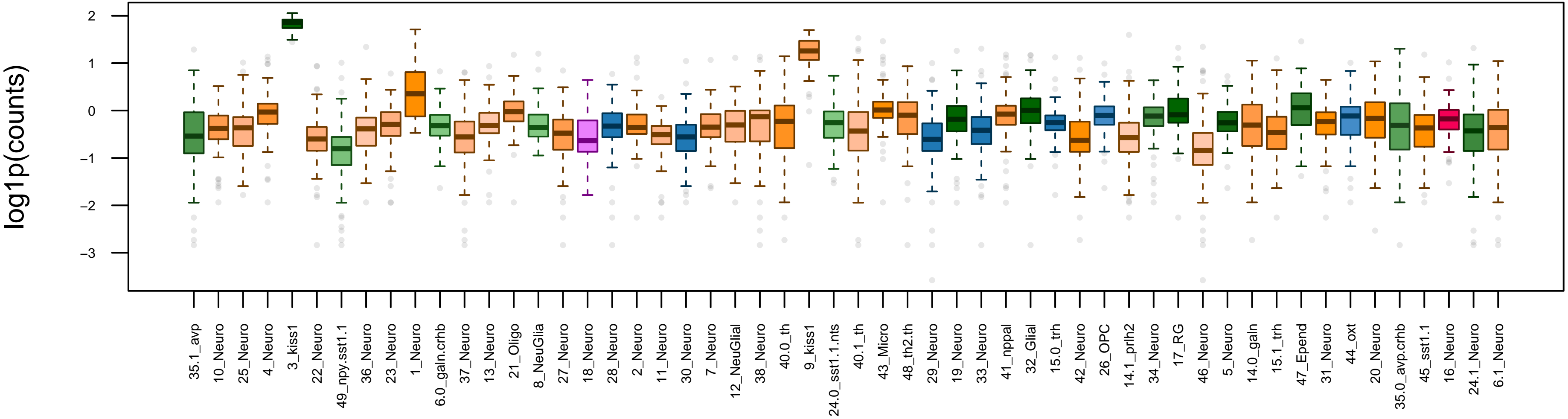

### cont_pre_Module m04; ngenes: 38

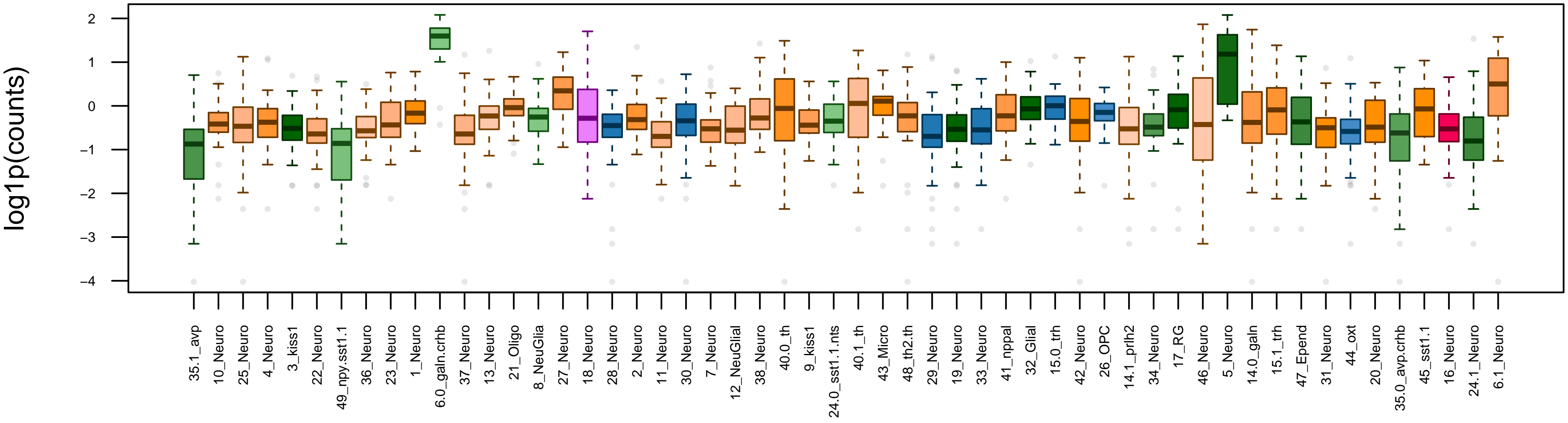

### cont_pre_Module m05; ngenes: 71

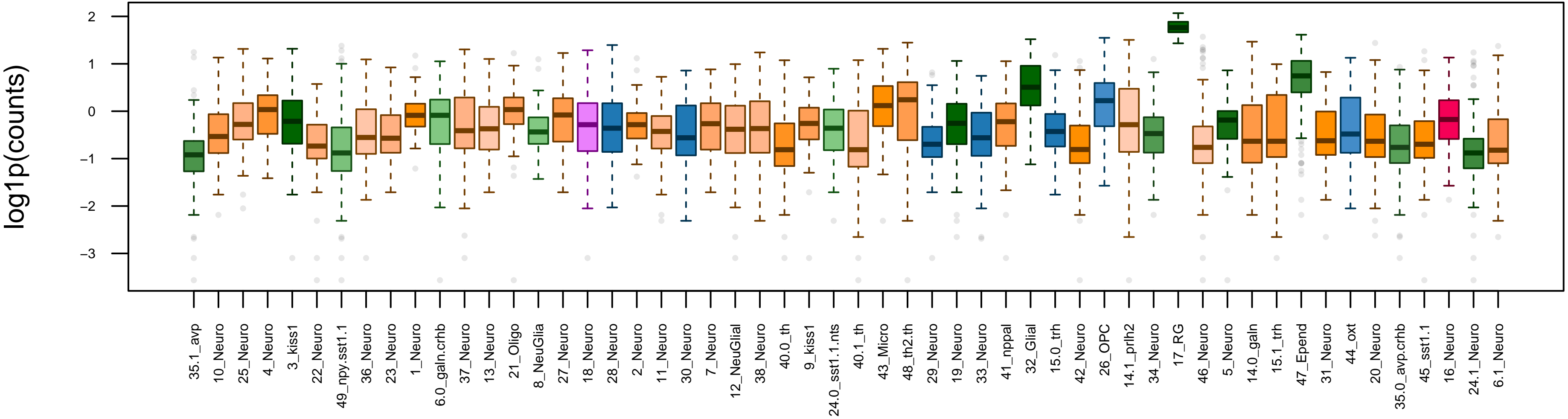

### cont_pre_Module m06; ngenes: 72

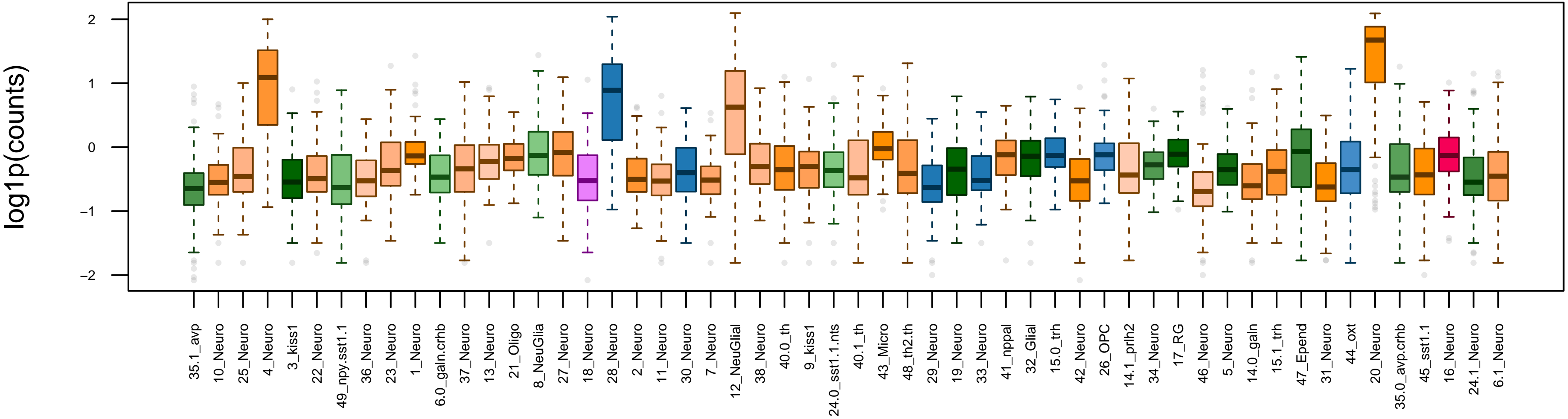

### cont_pre_Module m07; ngenes: 71

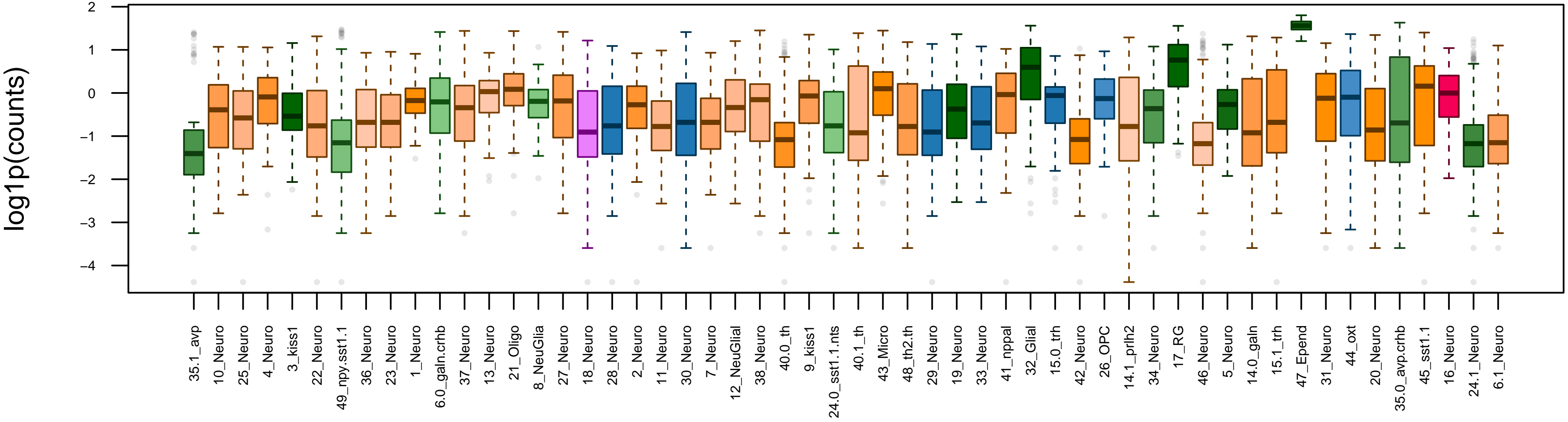

### cont_pre_Module m08; ngenes: 35

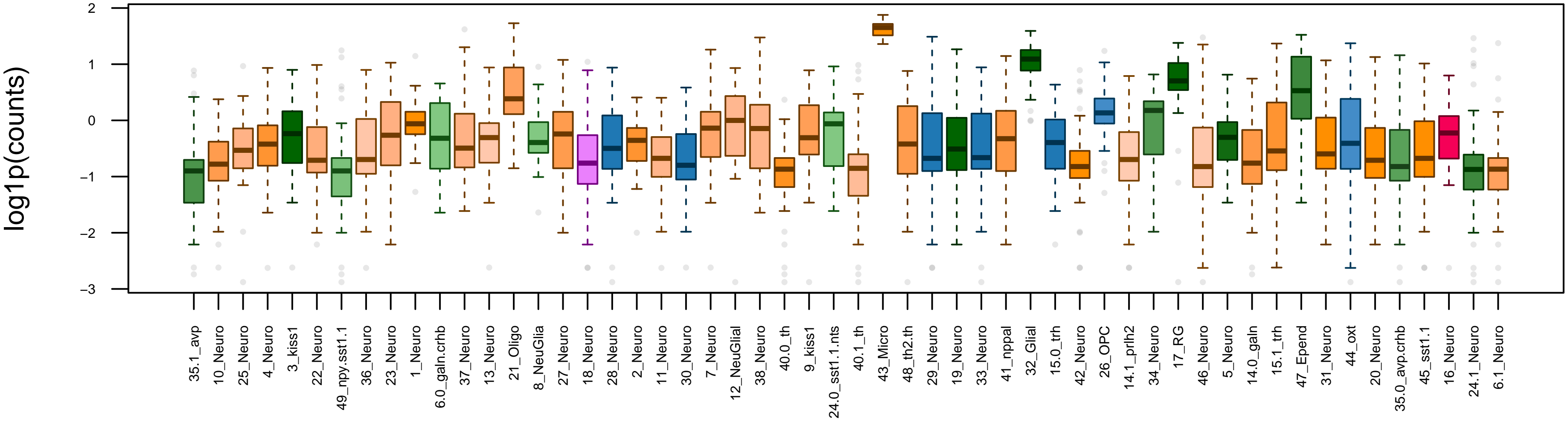

### cont_pre_Module m09; ngenes: 71

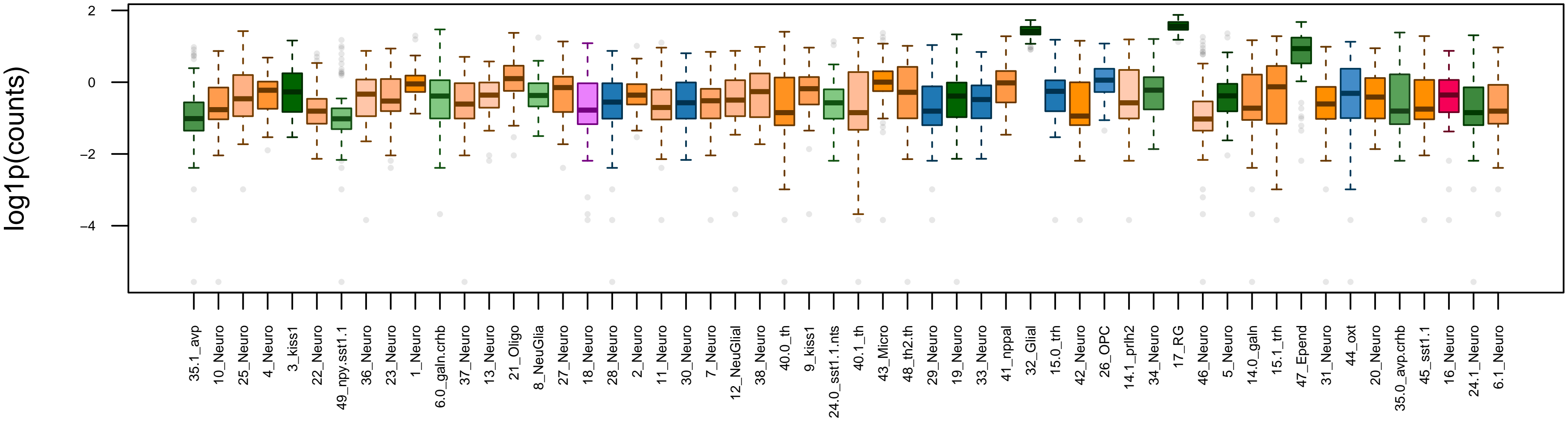

### cont_pre_Module m10; ngenes: 220

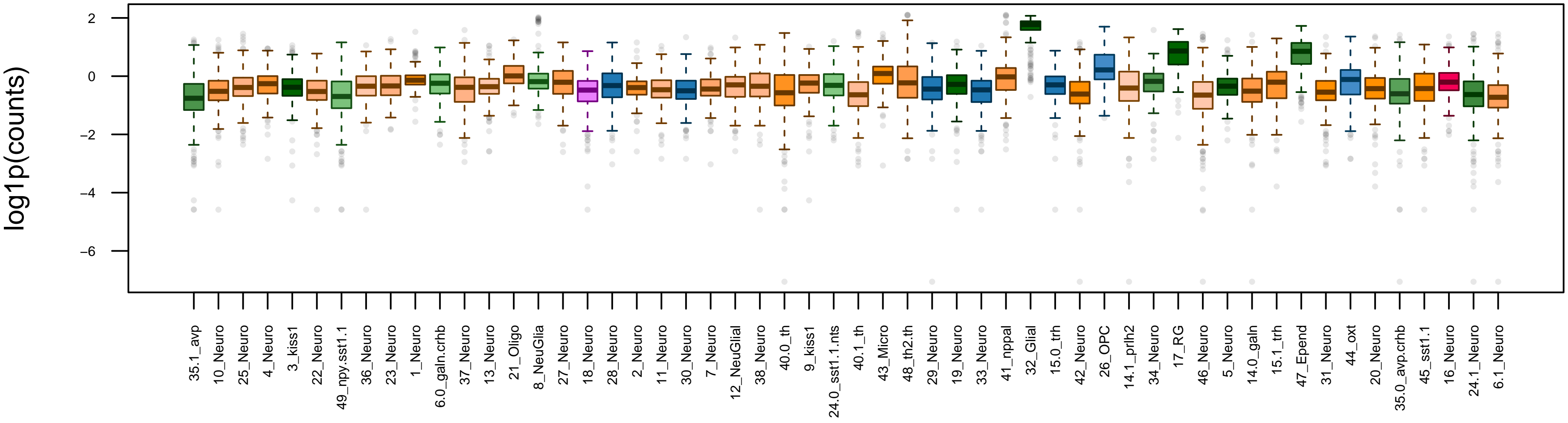

### cont_pre_Module m11; ngenes: 83

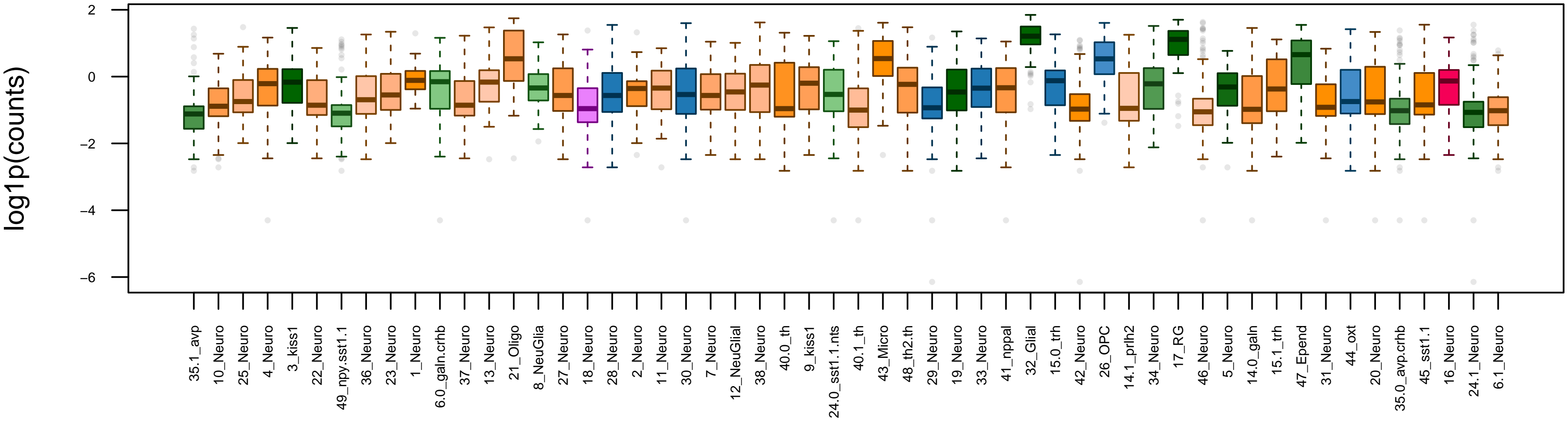

### cont_post_Module s01; ngenes: 61

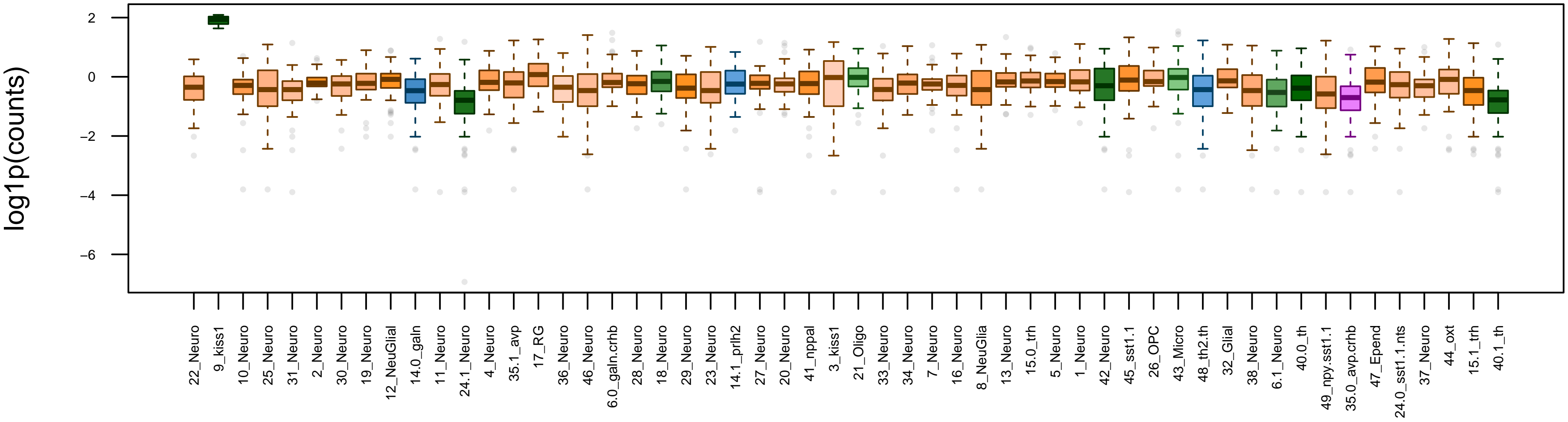

### cont_post_Module s02; ngenes: 381

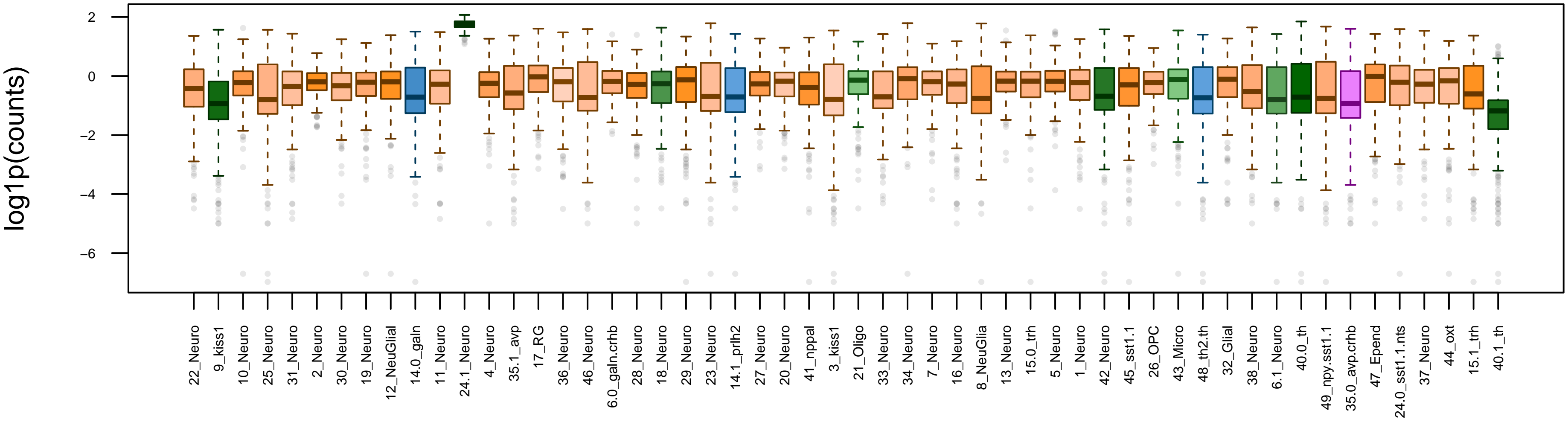

### cont_post_Module s03; ngenes: 79

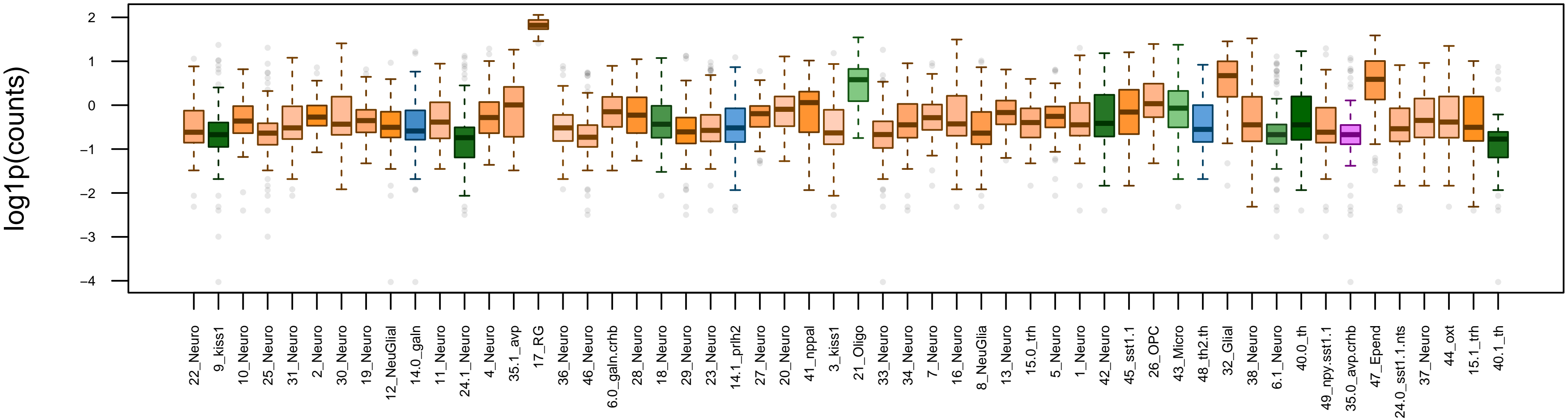

### cont_post_Module s04; ngenes: 2499

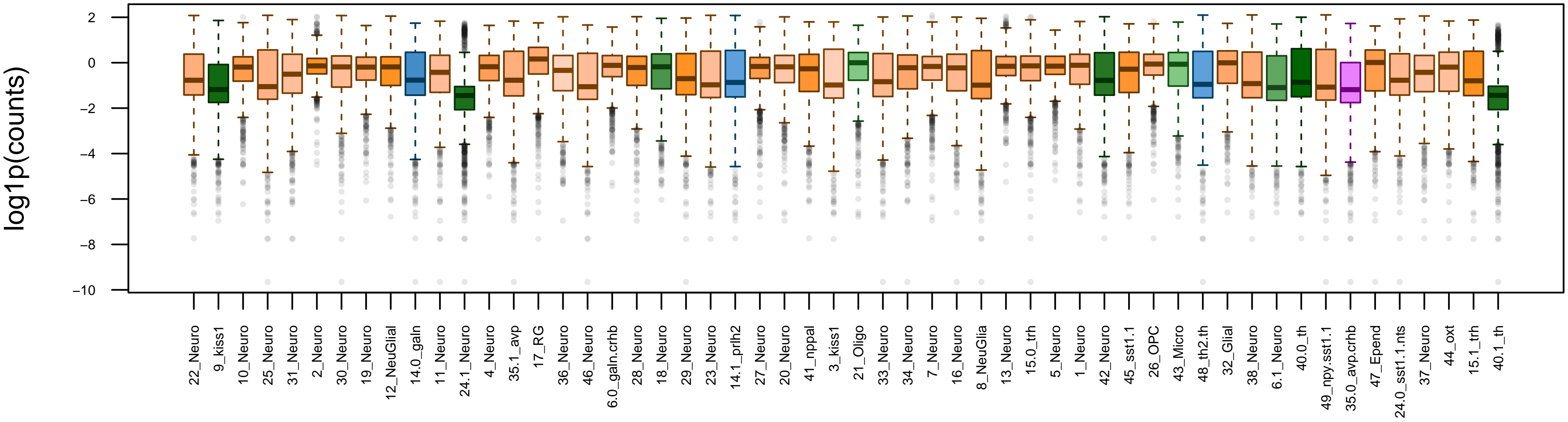

### cont_post_Module s05; ngenes: 81

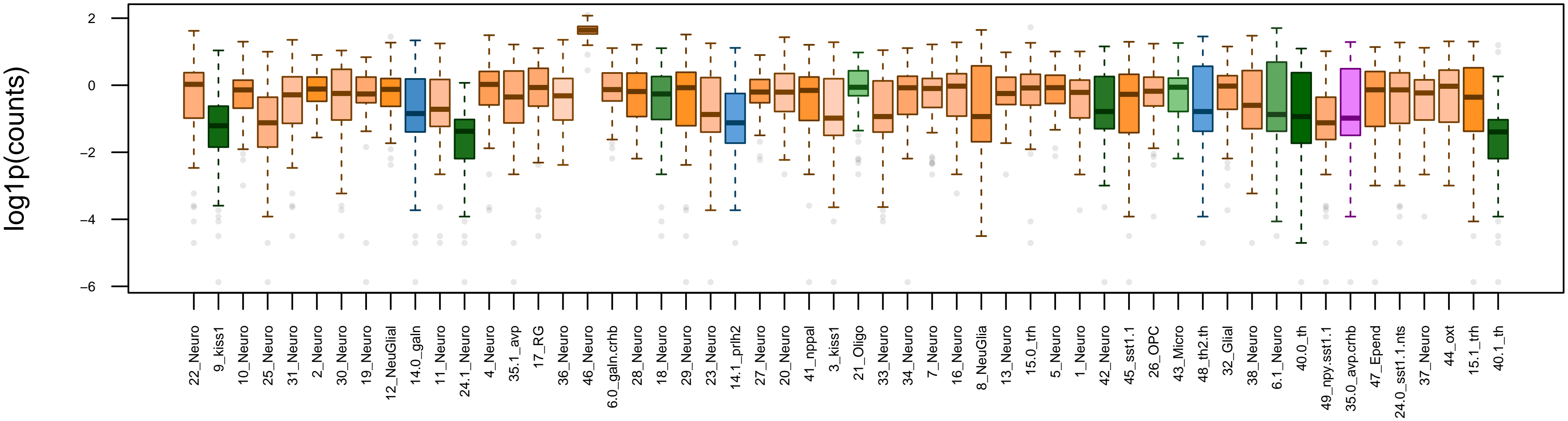

### cont_post_Module s06; ngenes: 129

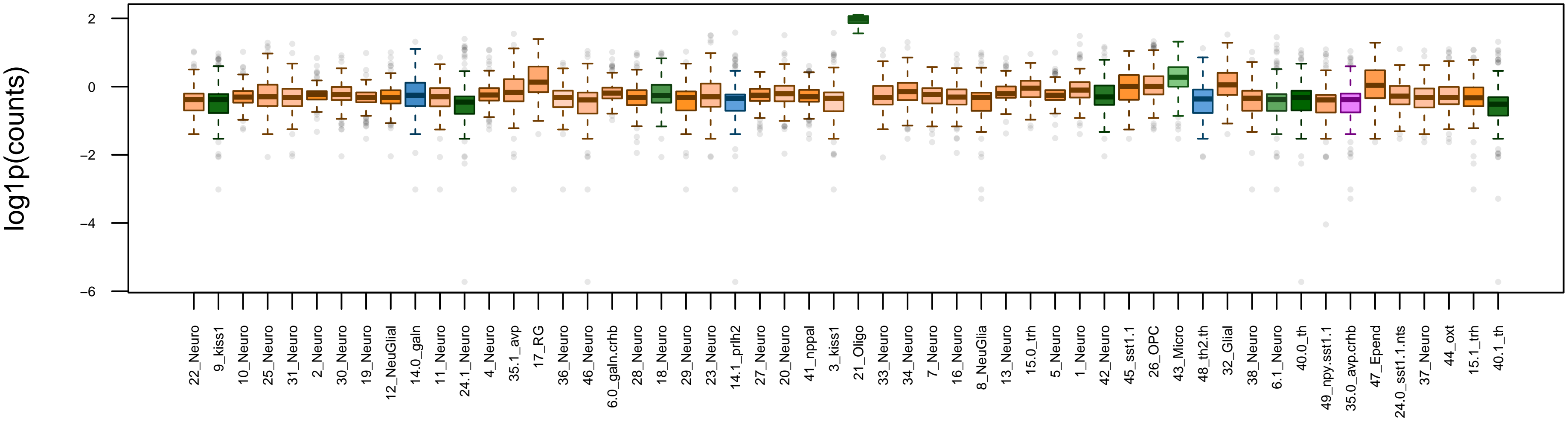

### cont_post_Module s07; ngenes: 76

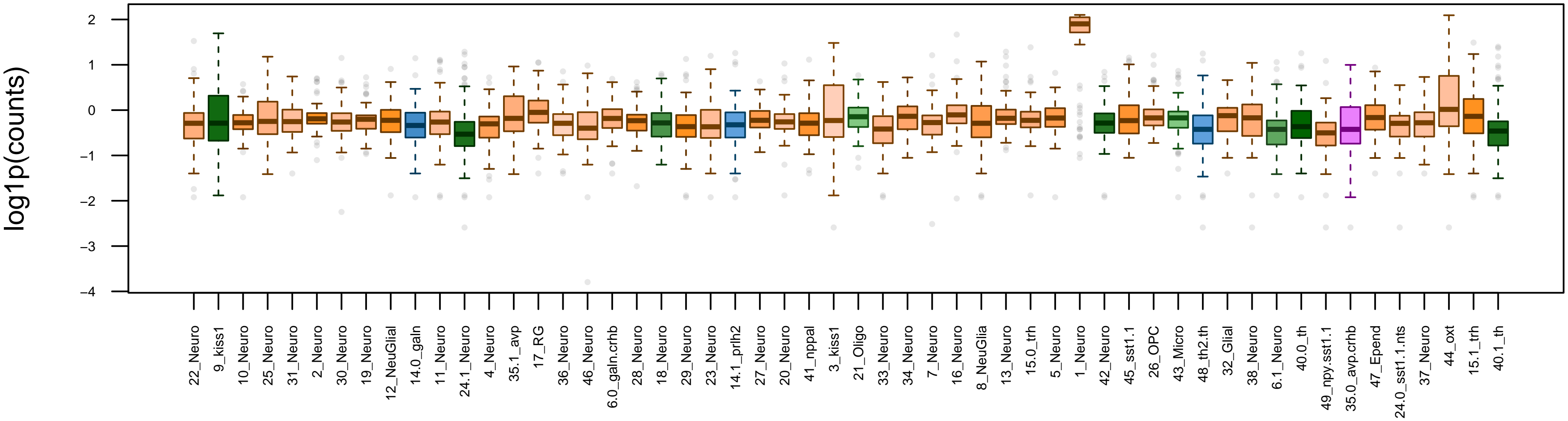

### cont_post_Module s08; ngenes: 31

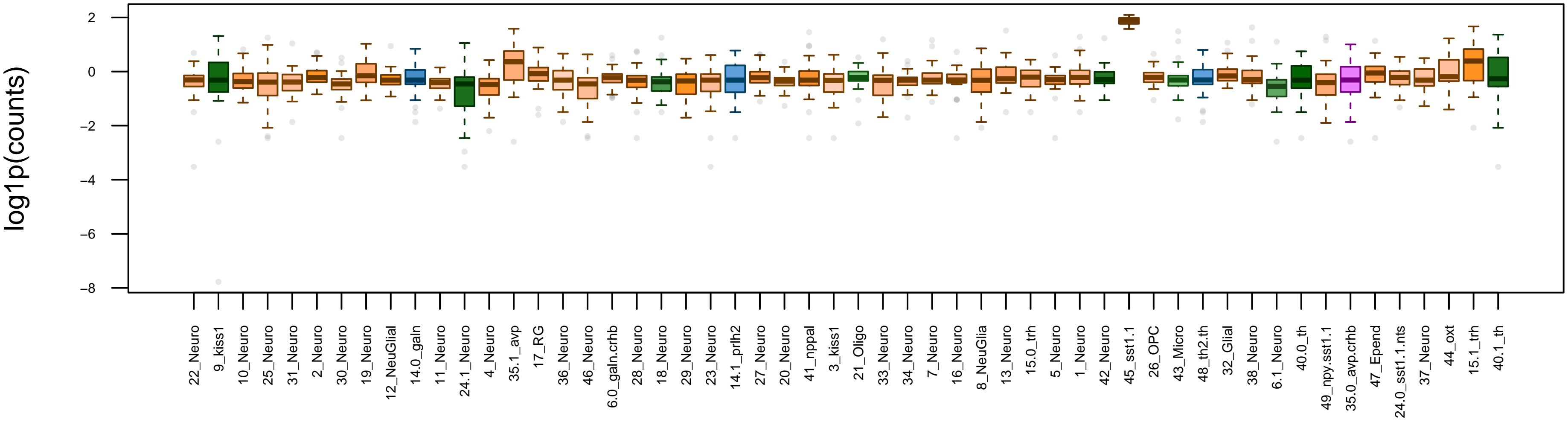

### cont_post_Module s09; ngenes: 72

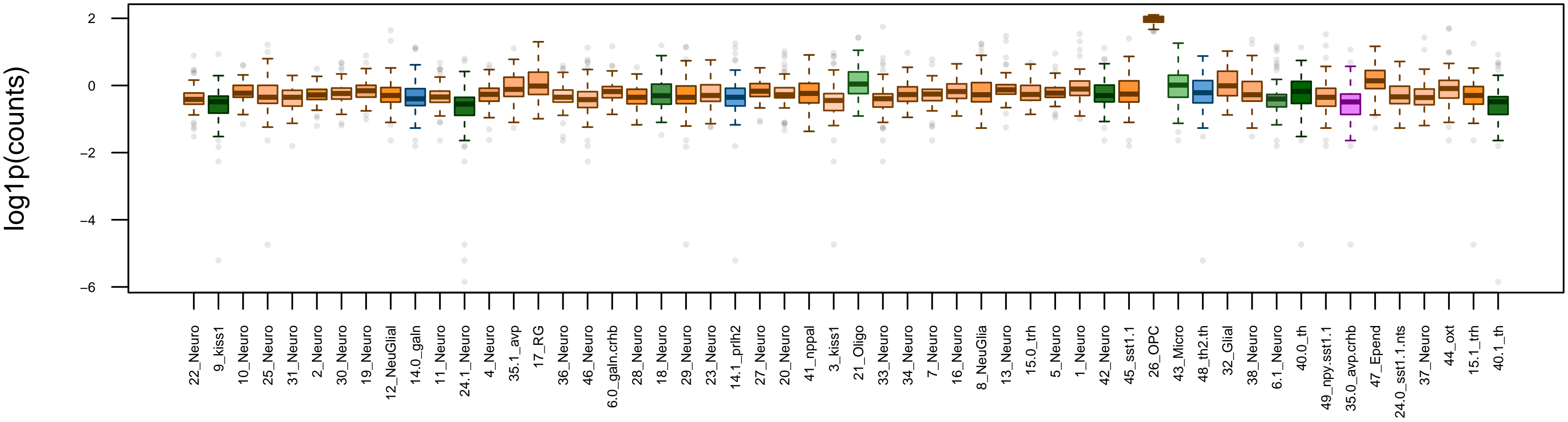

### cont_post_Module s10; ngenes: 192

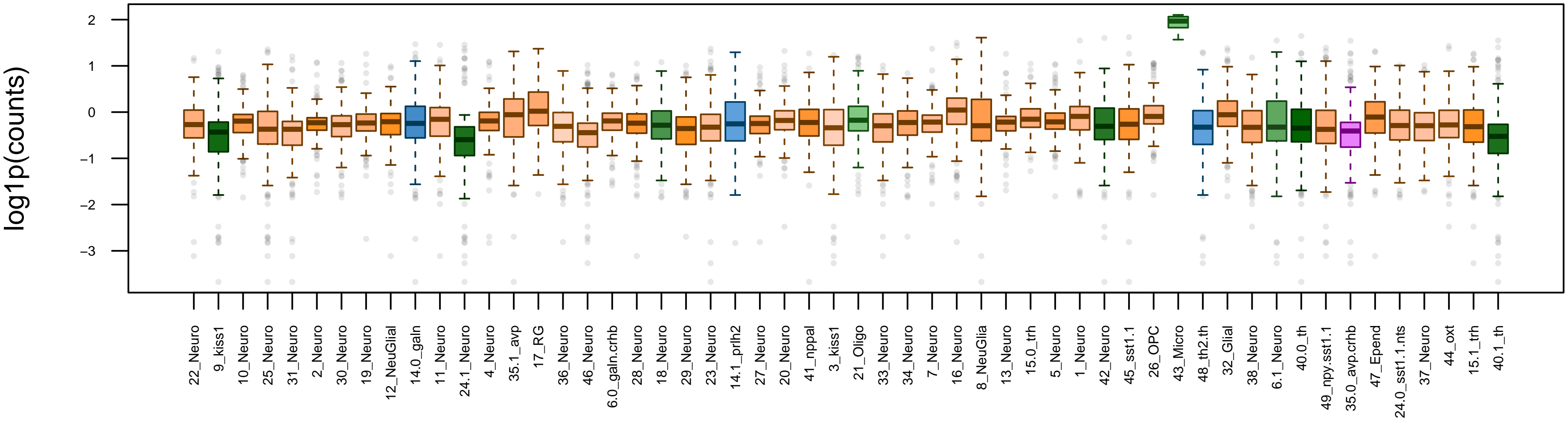

### cont_post_Module s11; ngenes: 104

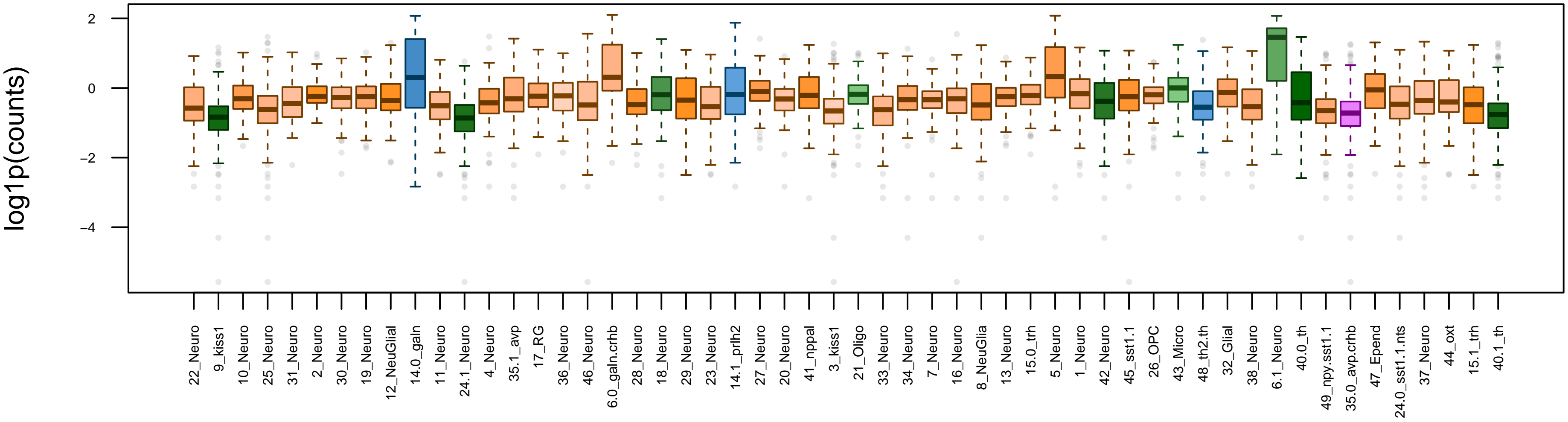

### cont_post_Module s12; ngenes: 124

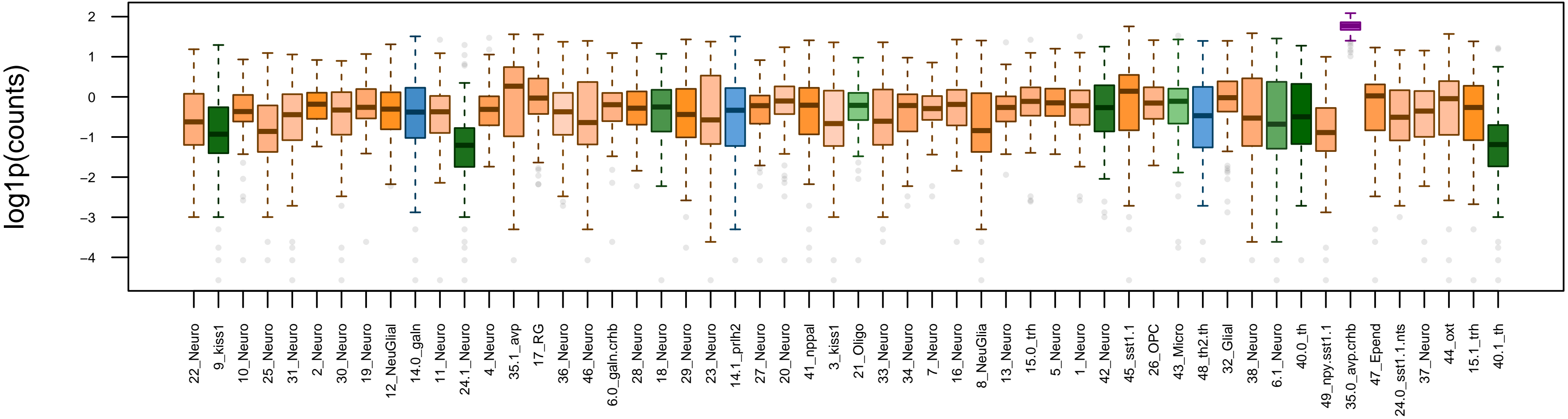

### cont_post_Module s13; ngenes: 218

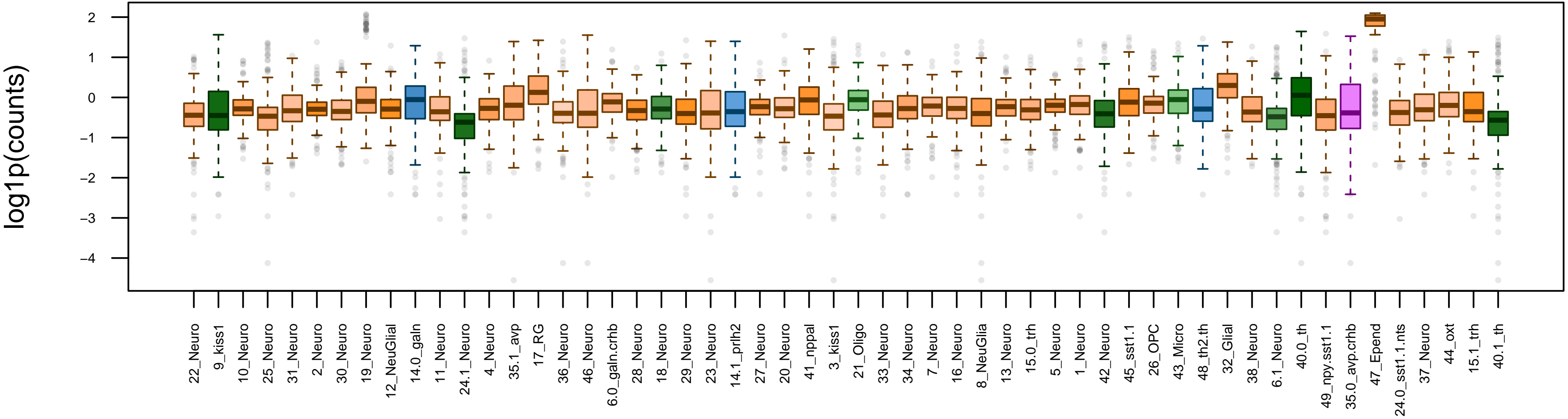

### cont_post_Module s14; ngenes: 370

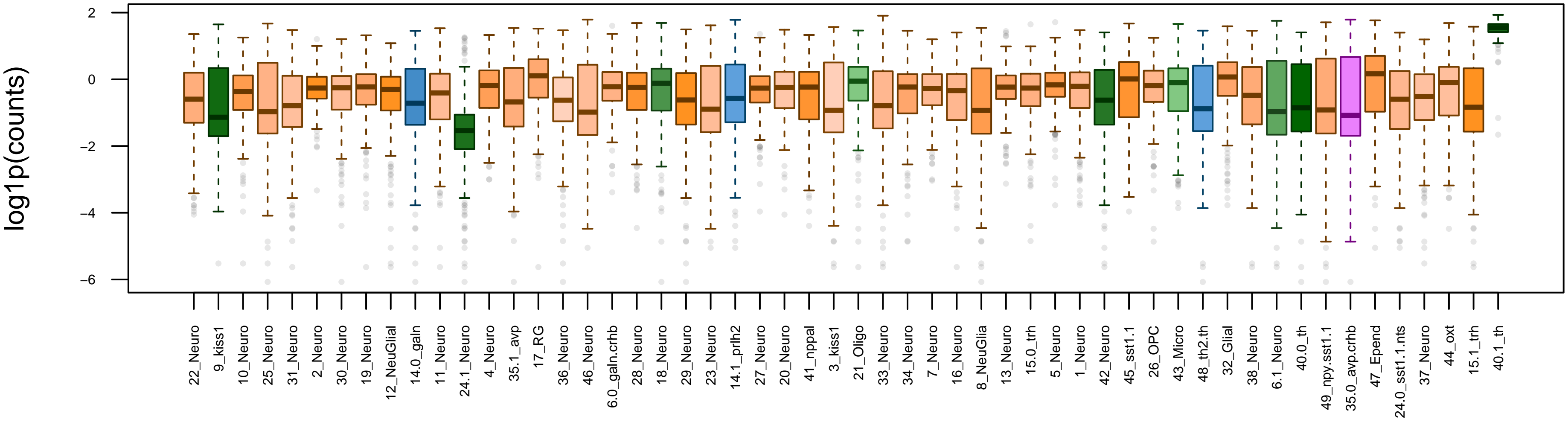

### cont_post_Module s15; ngenes: 170

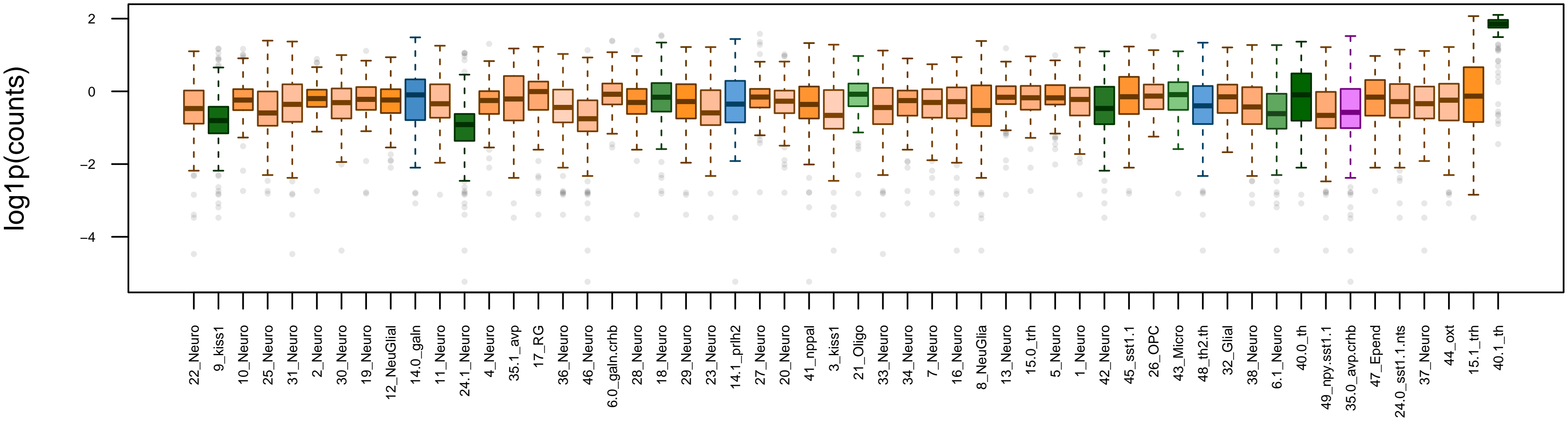

### cont_post_Module m01; ngenes: 47

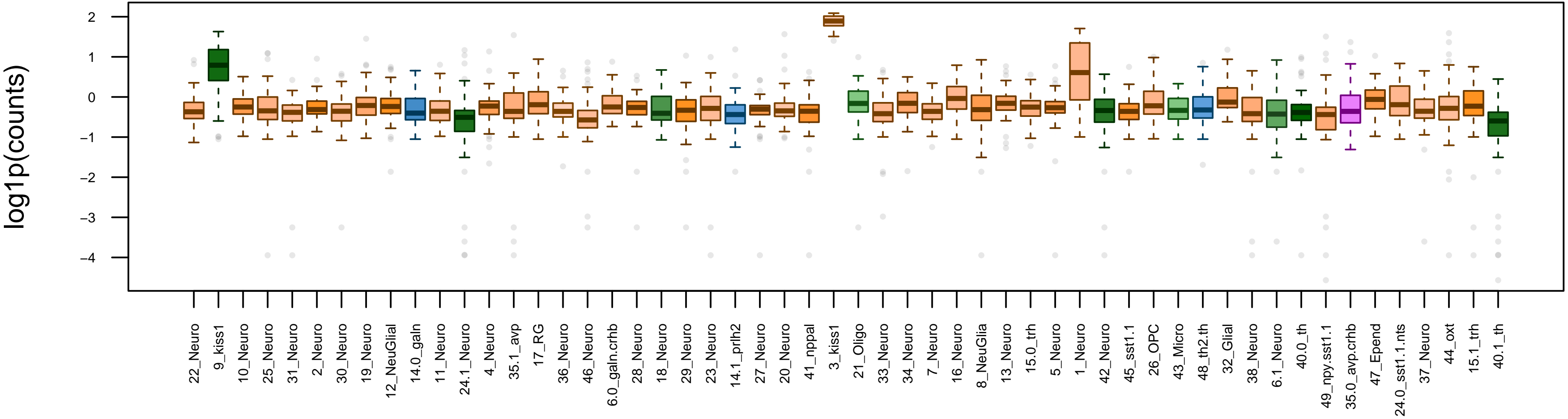

### cont_post_Module m02; ngenes: 68

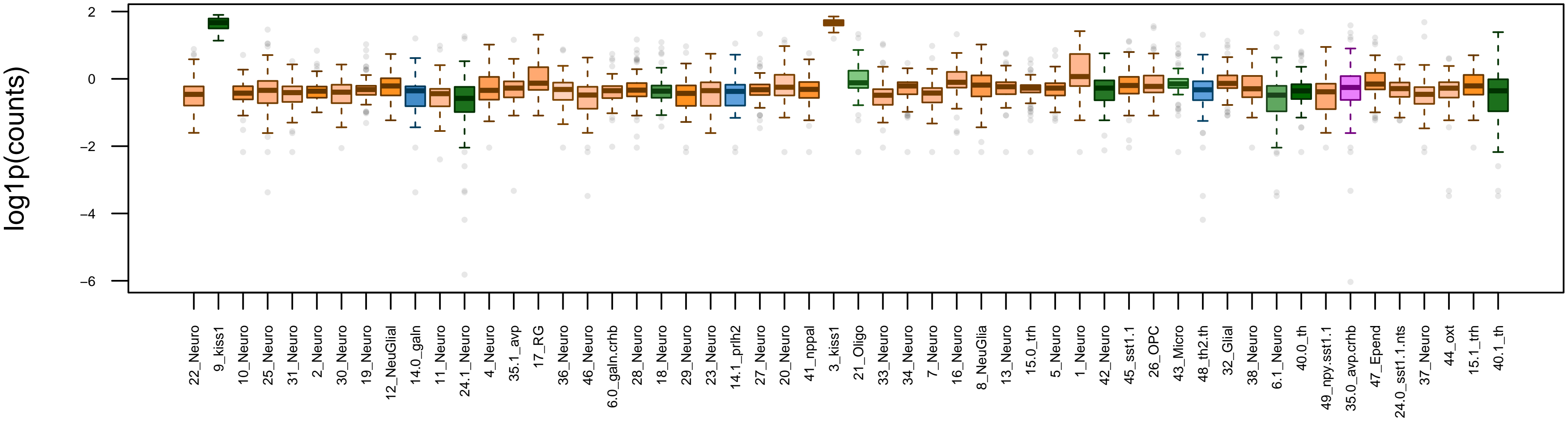

### cont_post_Module m03; ngenes: 41

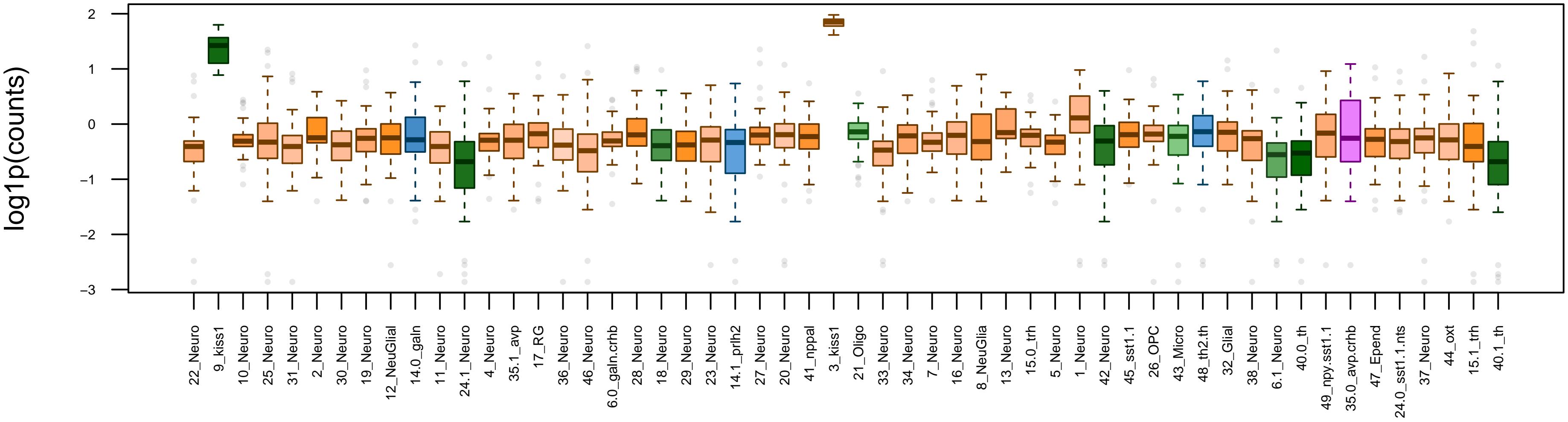

### cont_post_Module m04; ngenes: 42

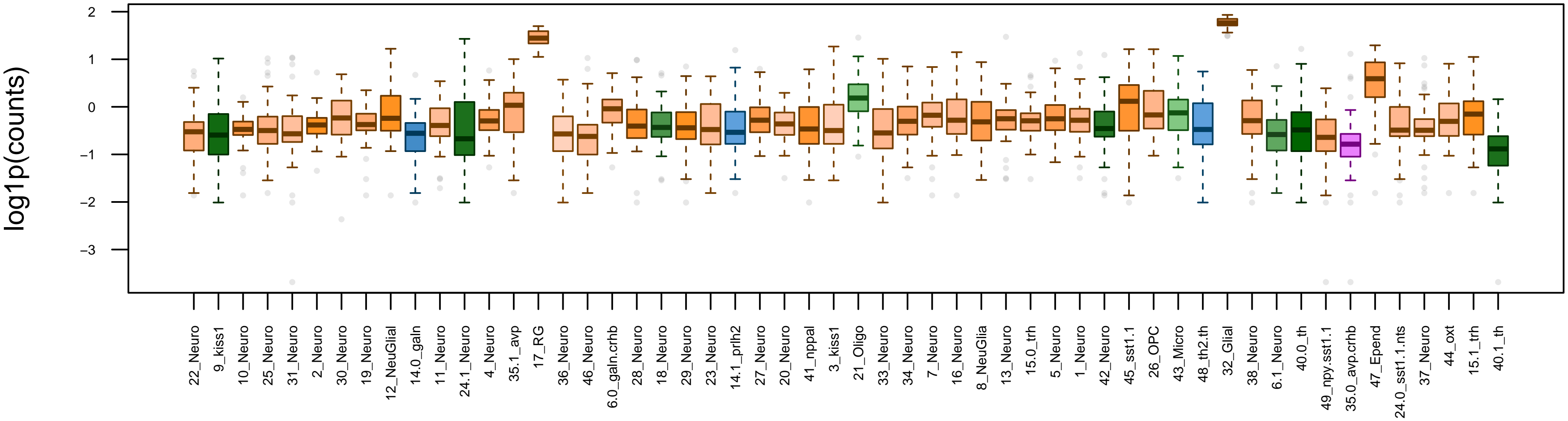

### cont_post_Module m05; ngenes: 63

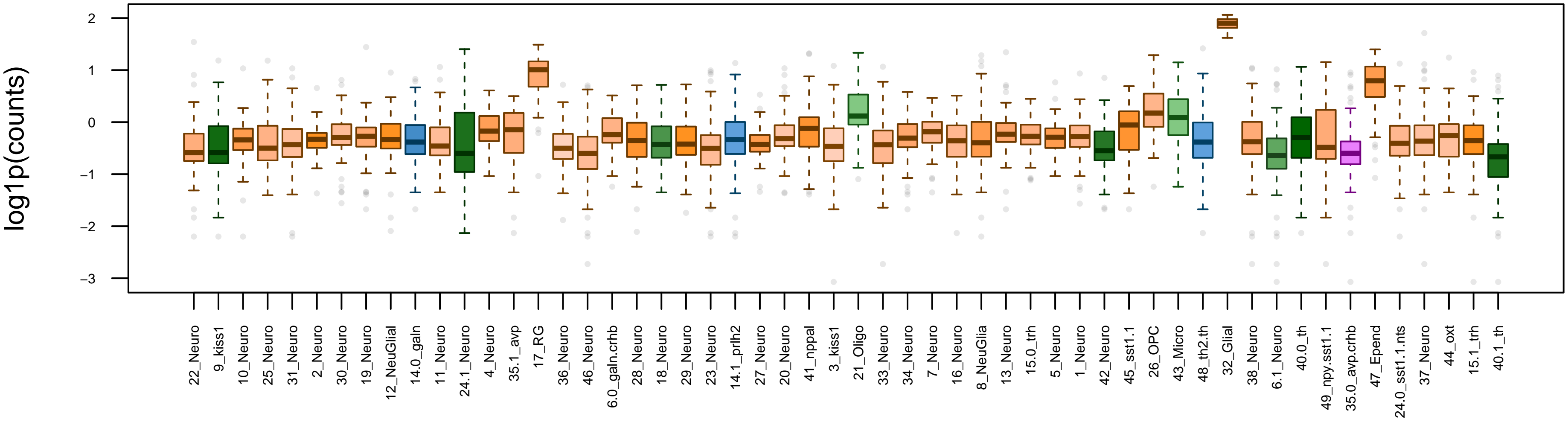

### cont_post_Module m06; ngenes: 105

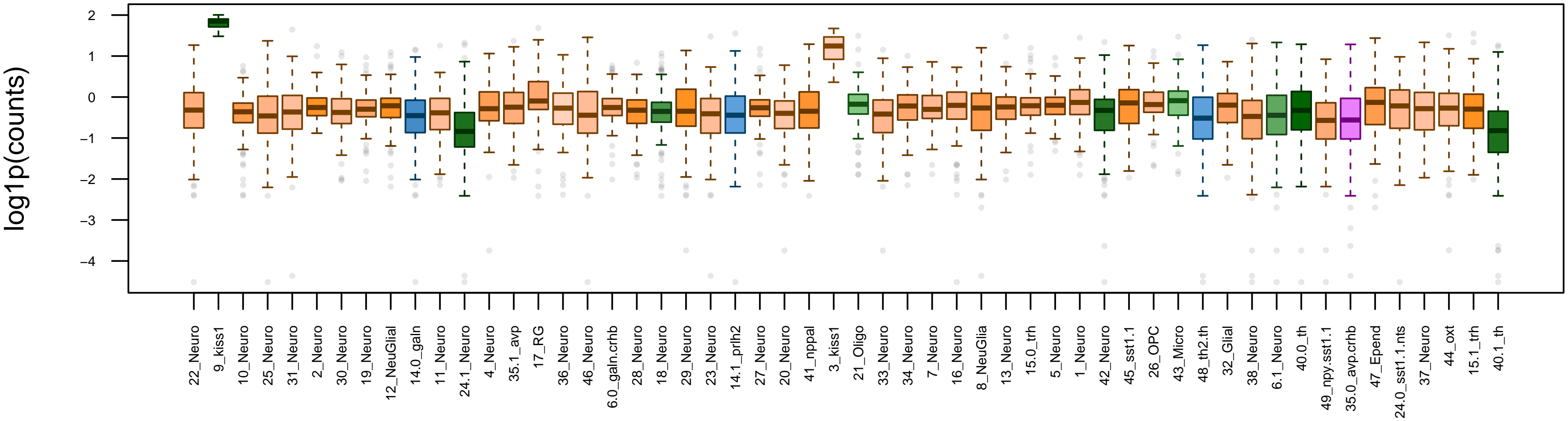

### cont_post_Module m07; ngenes: 36

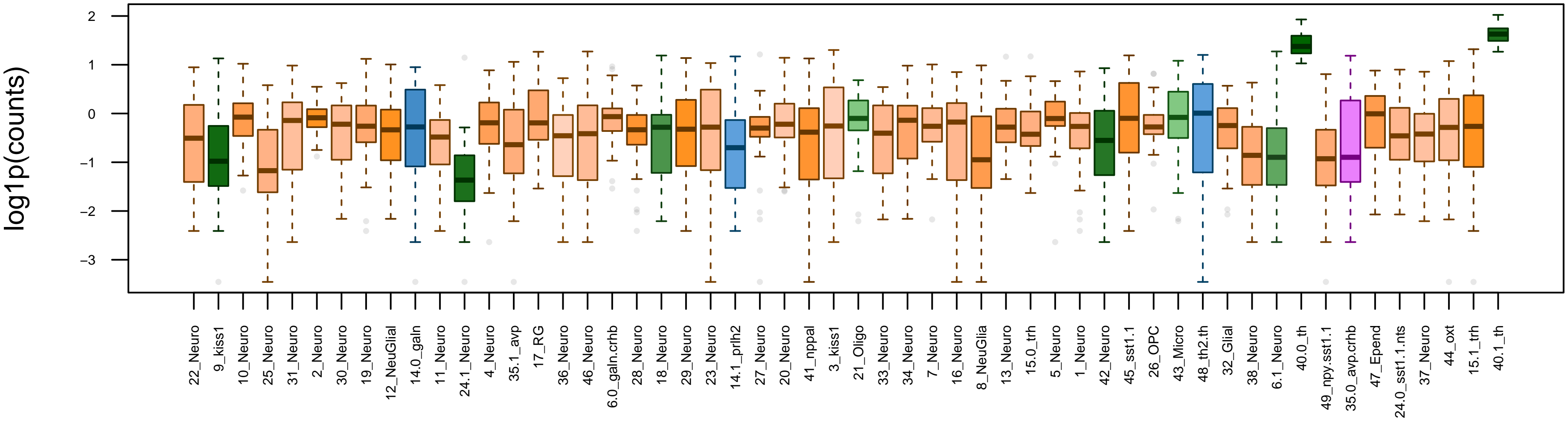

### cont_post_Module m08; ngenes: 62

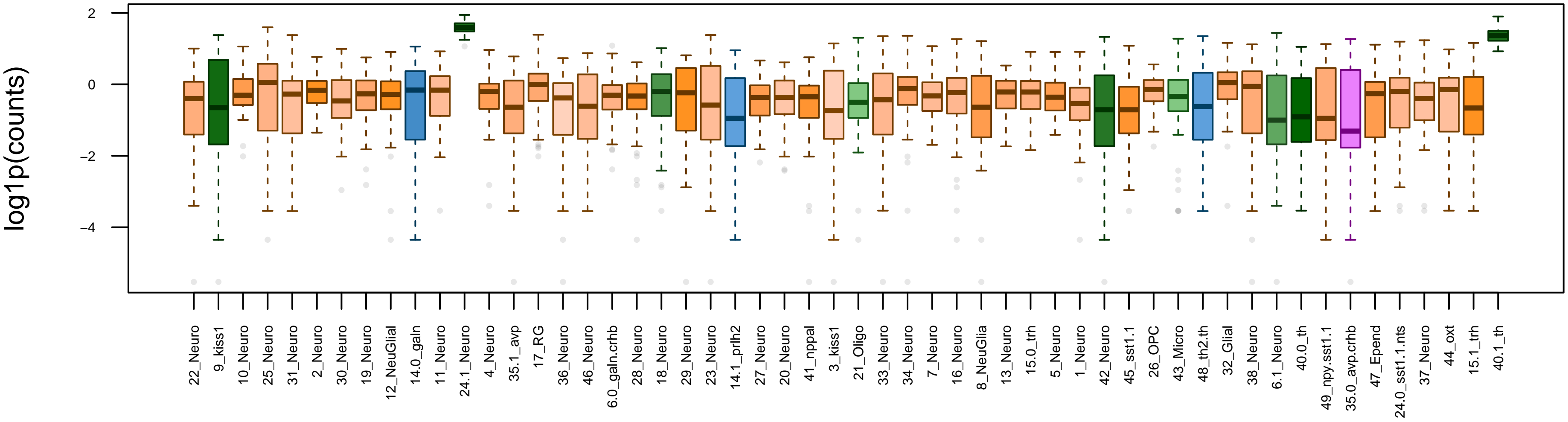

### cont_post_Module m09; ngenes: 35

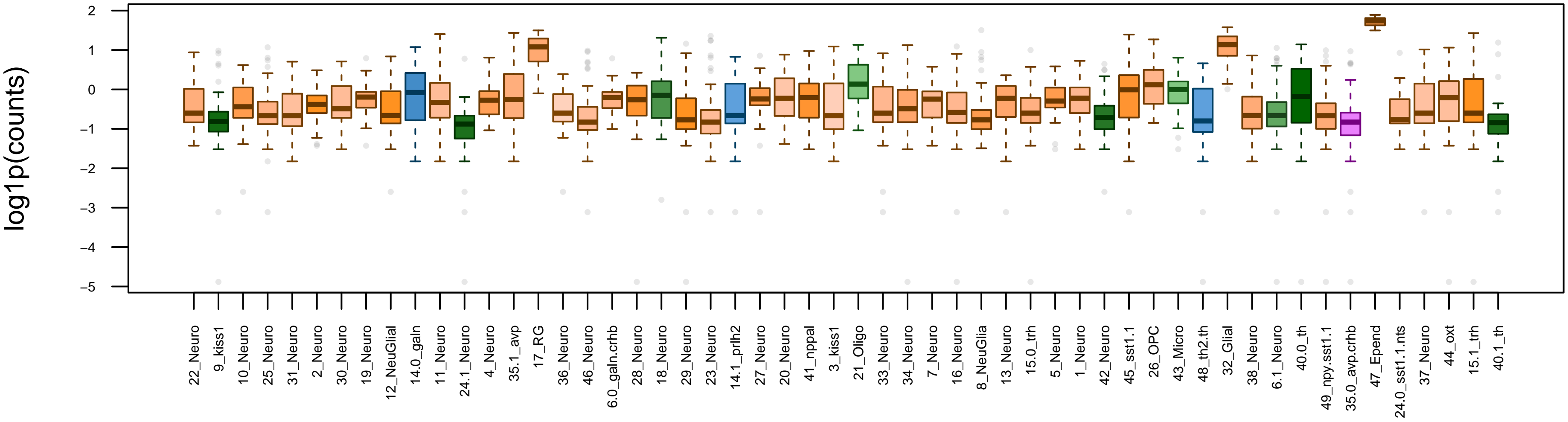

### cont_post_Module m10; ngenes: 55

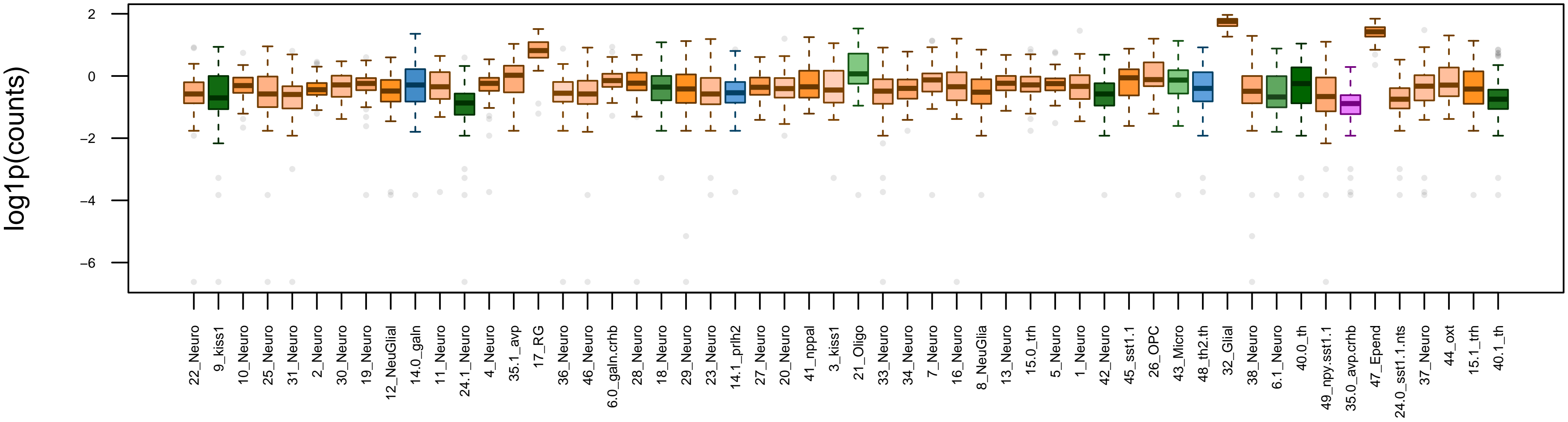

### cont_post_Module m11; ngenes: 51

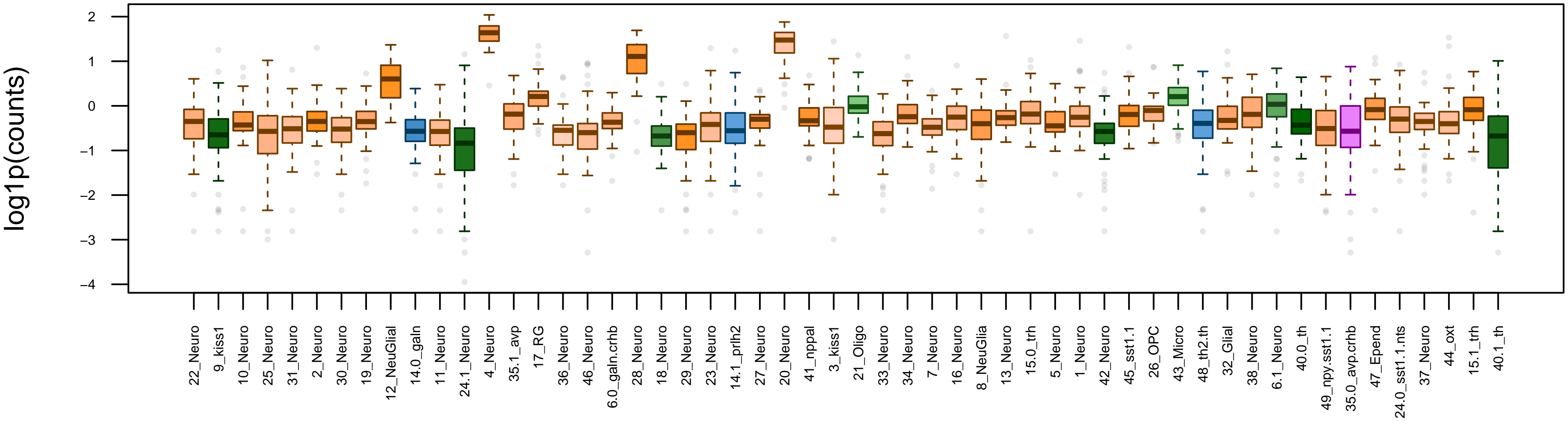

### cont_post_Module m12; ngenes: 66

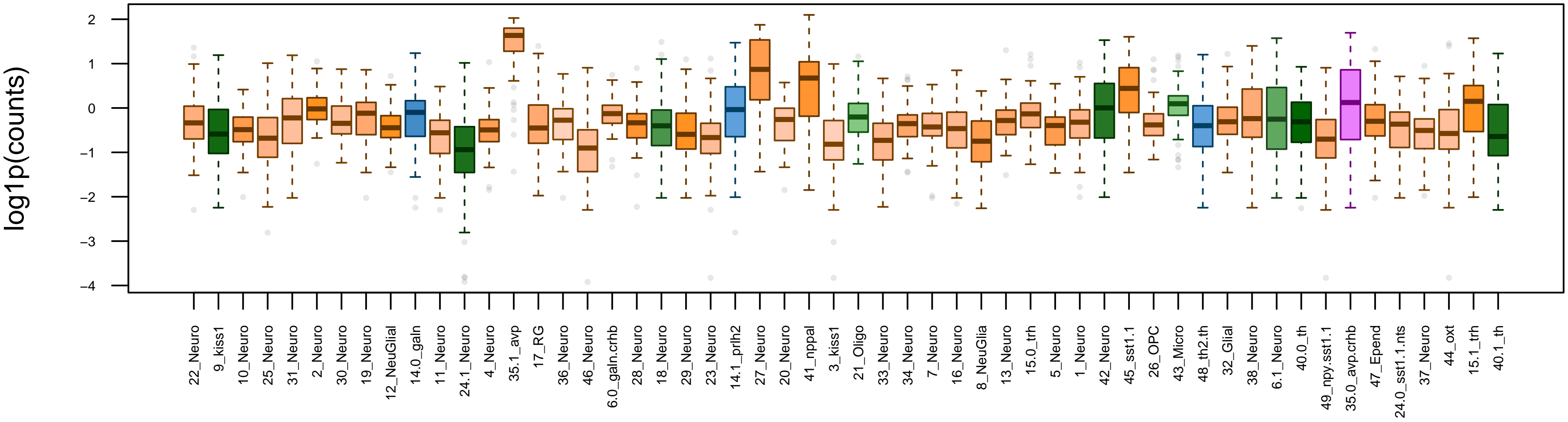

### cont_post_Module m13; ngenes: 123

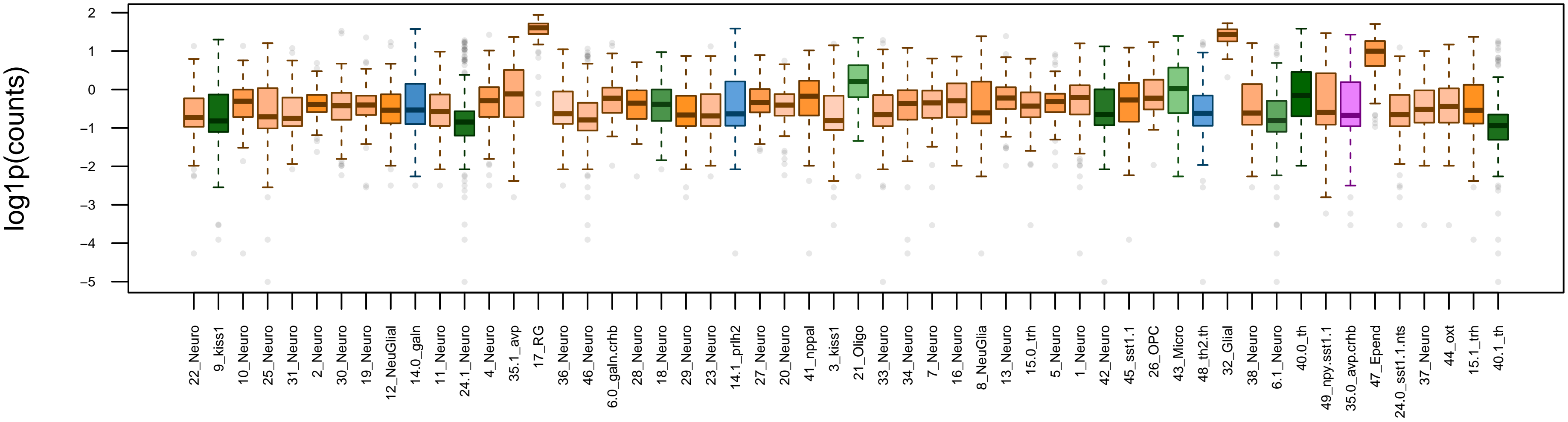

### cont_post_Module m14; ngenes: 56

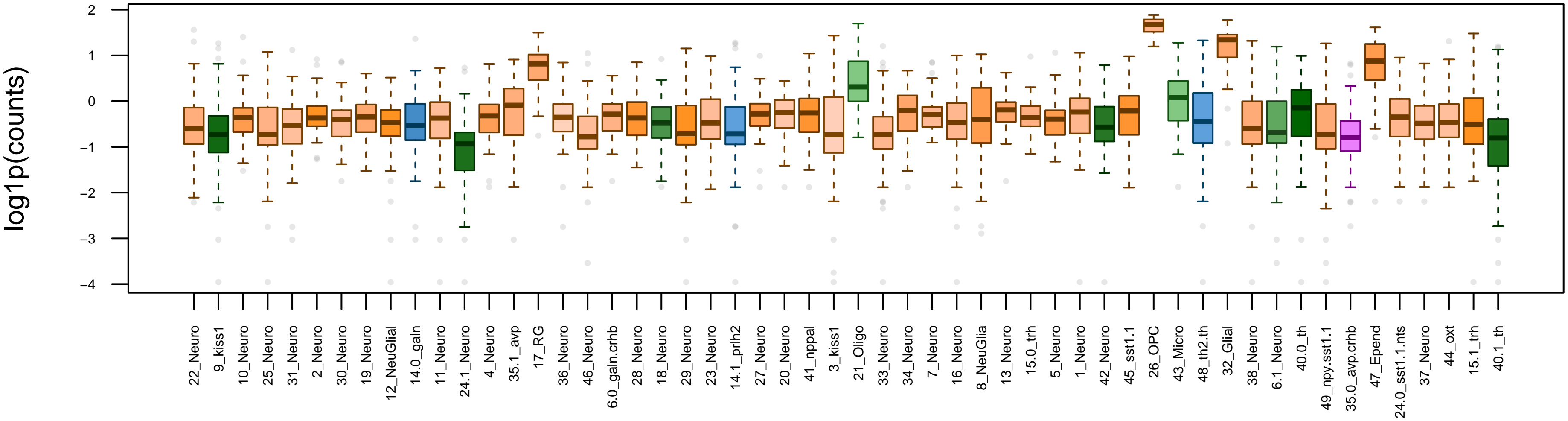

### cont_post_Module m15; ngenes: 36

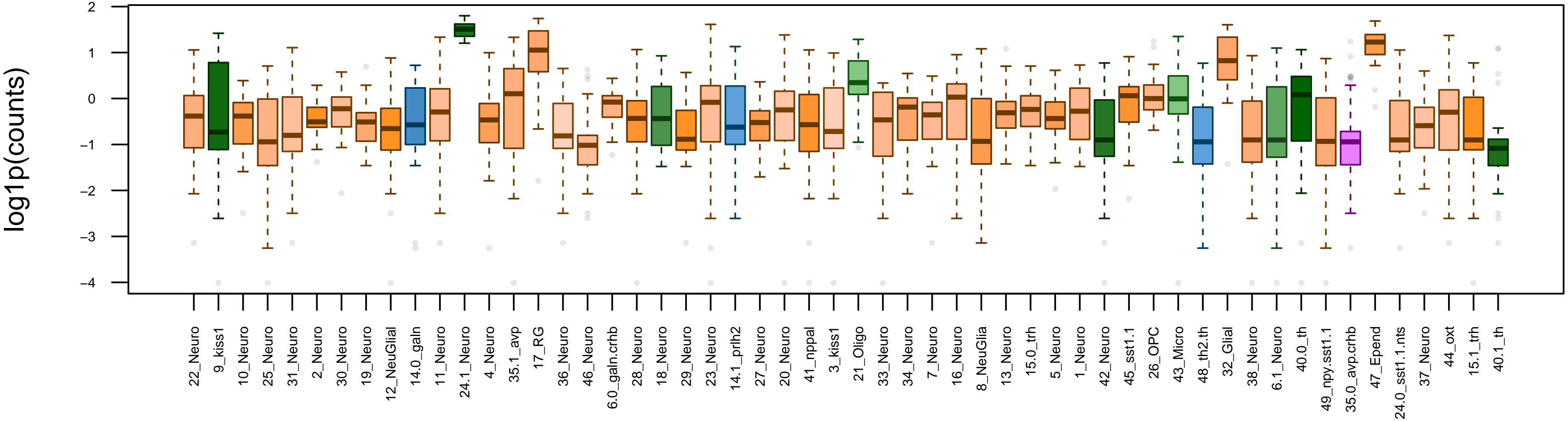

### cont_post_Module m16; ngenes: 45

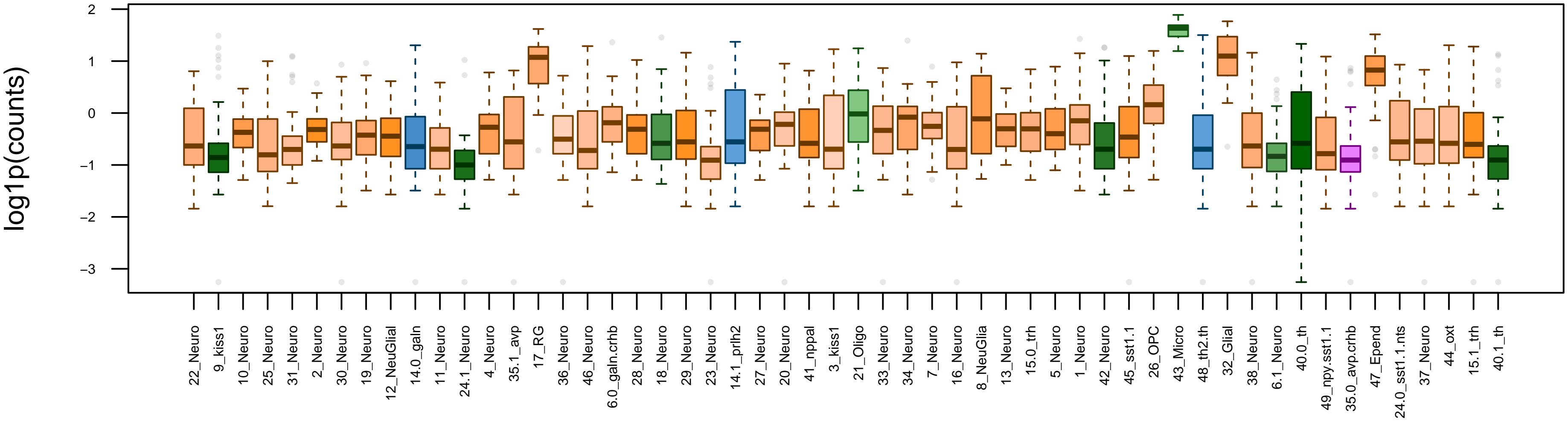

### cont_post_Module m17; ngenes: 36

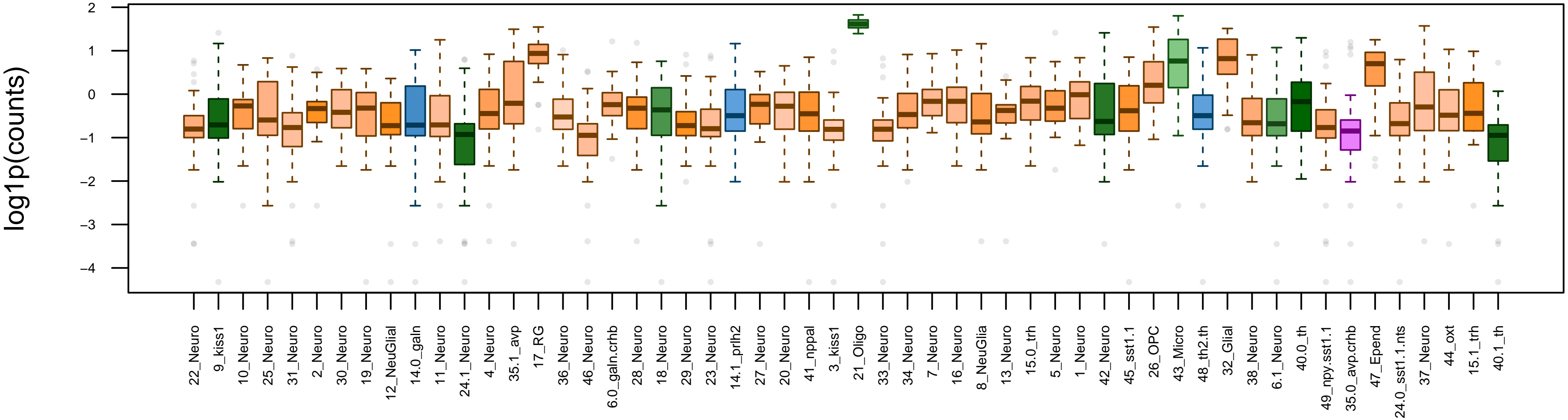

### bPAC_pre_Module s01; ngenes: 111

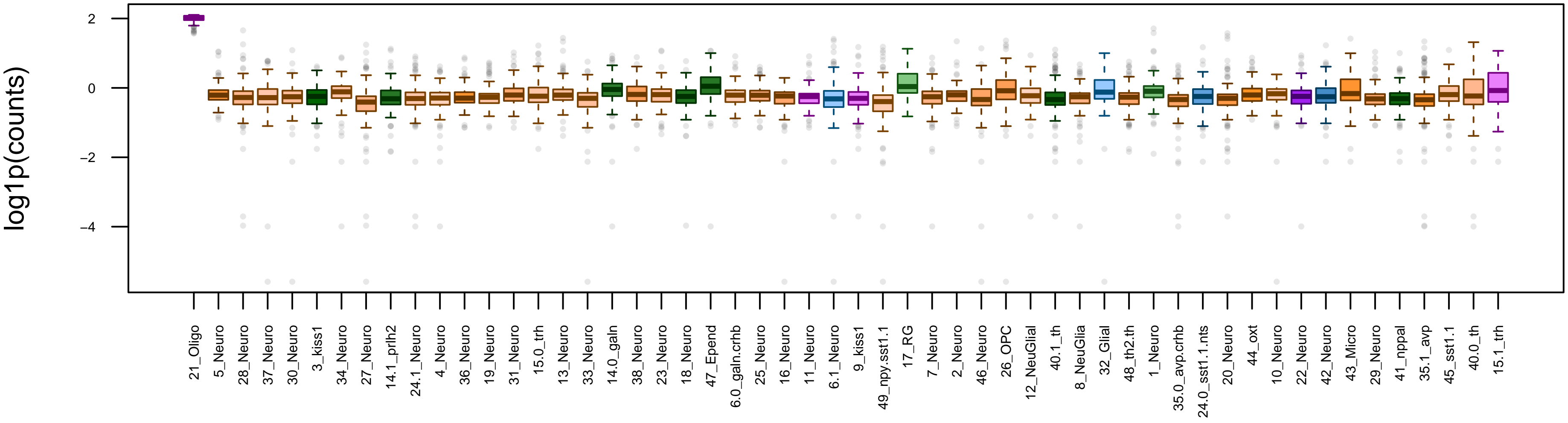

### bPAC_pre_Module s02; ngenes: 49

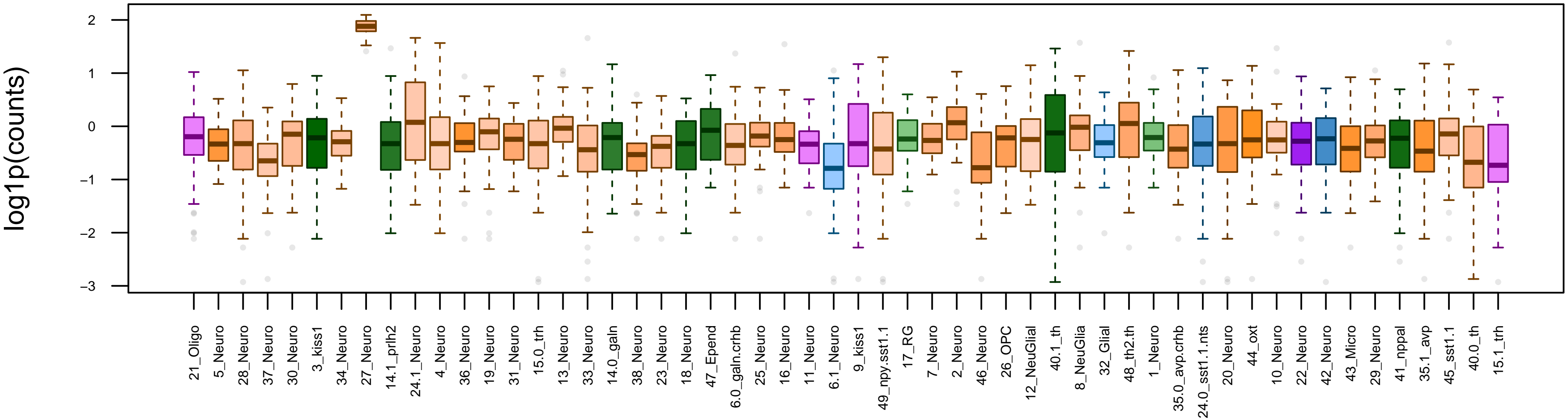

### bPAC_pre_Module s03; ngenes: 238

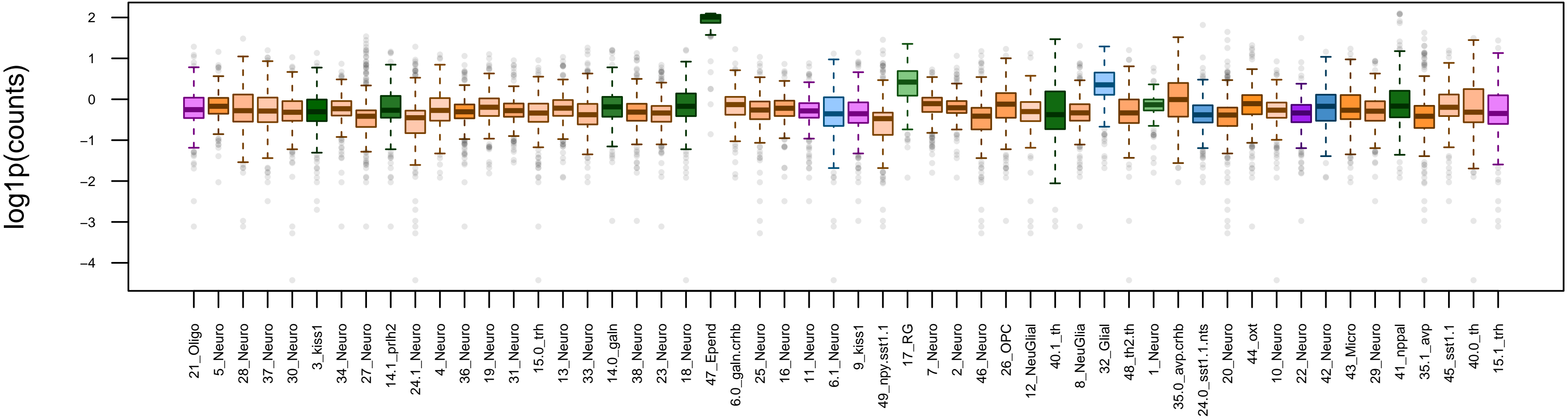

### bPAC_pre_Module s04; ngenes: 30

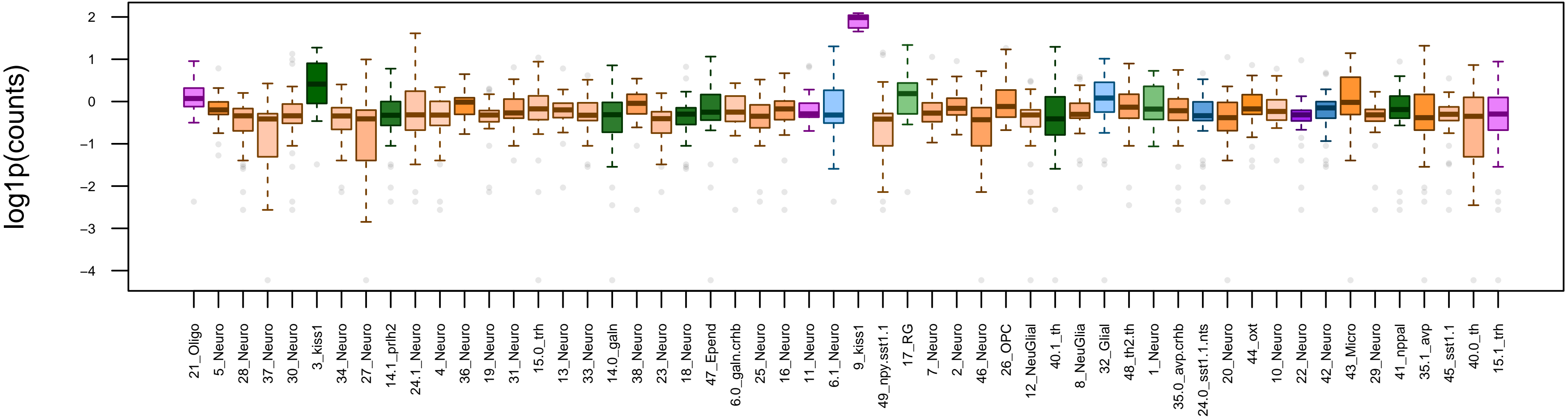

### bPAC_pre_Module s05; ngenes: 317

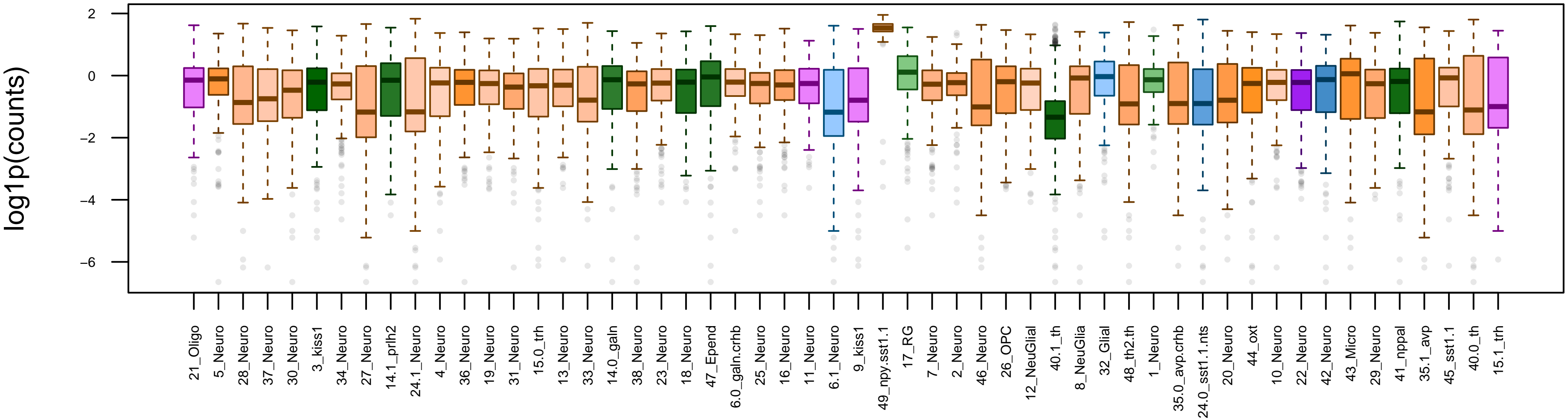

### bPAC_pre_Module s06; ngenes: 81

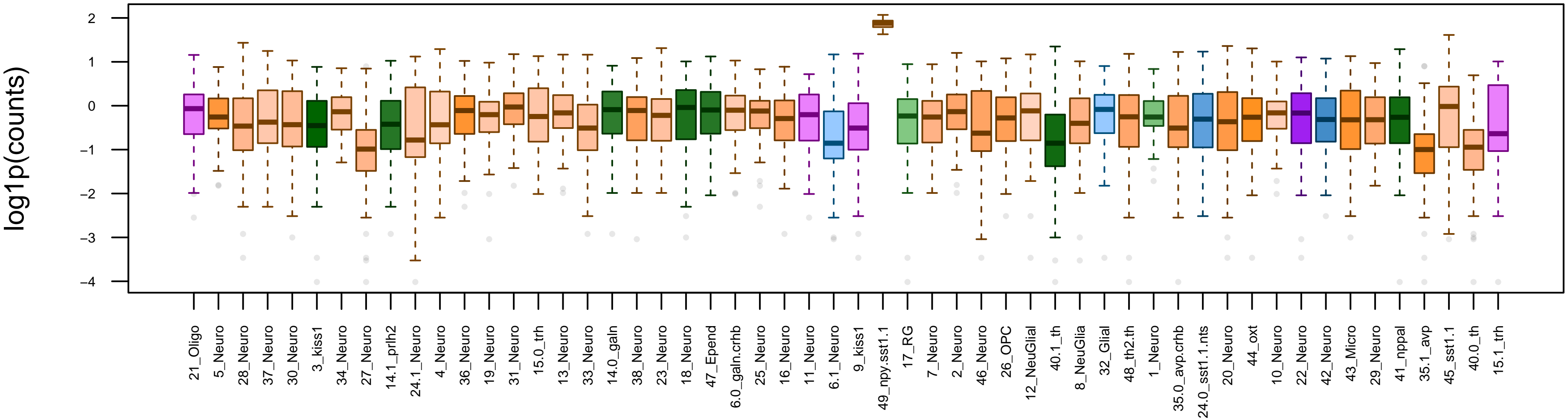

### bPAC_pre_Module s07; ngenes: 69

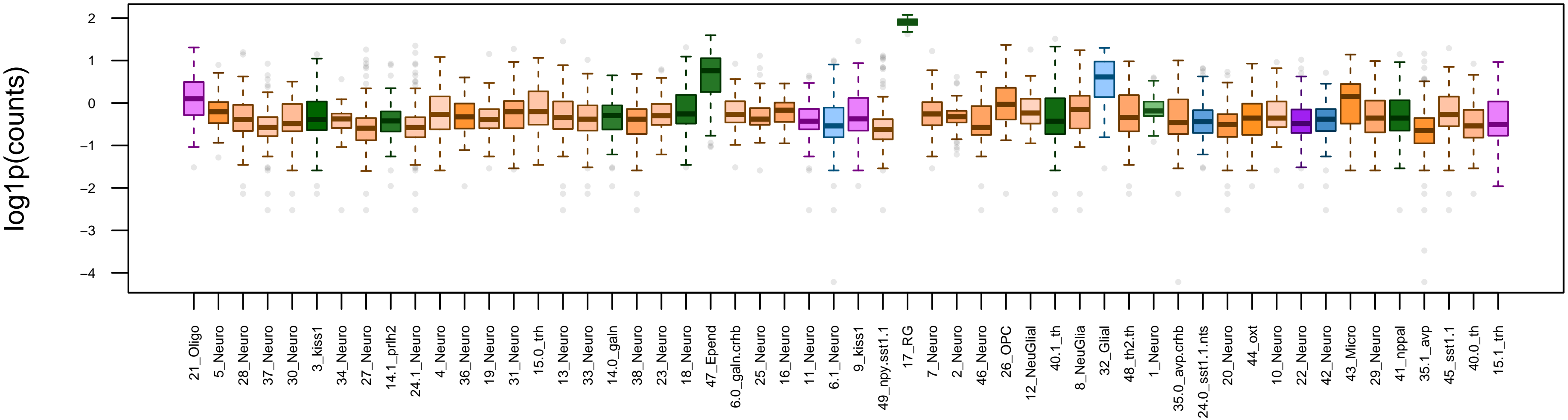

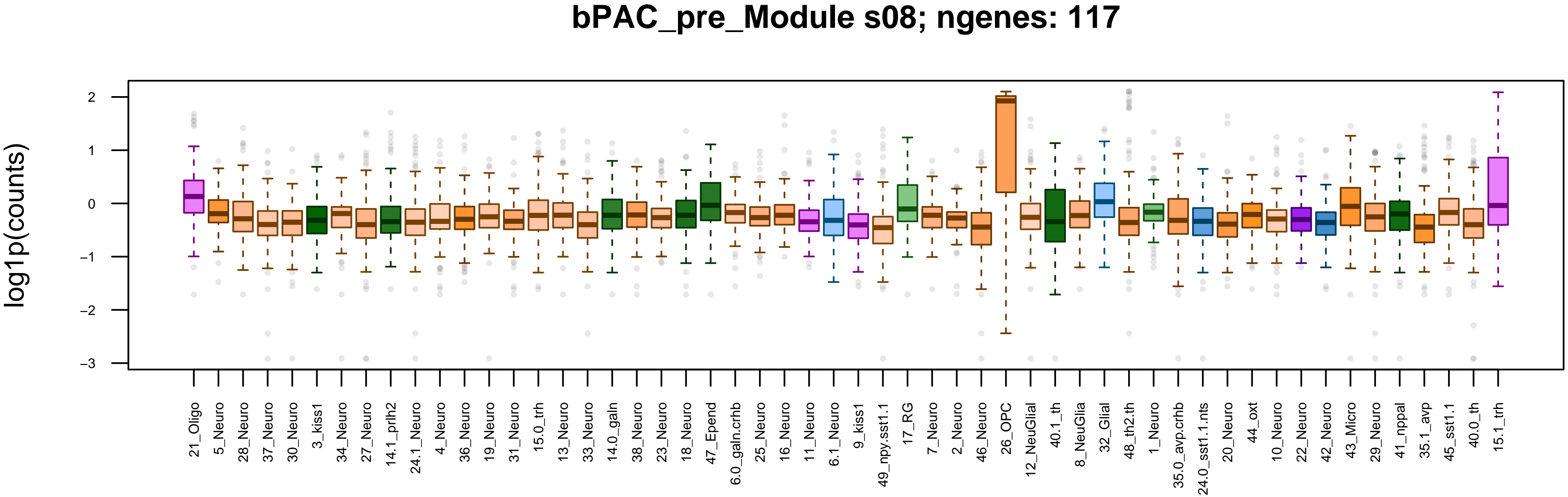

bPAC_pre_Module s08; ngenes: 117
log1p(counts)
2
1
0
−1
−2
−3
21_Oligo
5_Neuro
28_Neuro
37_Neuro
30_Neuro
3_kiss1
34_Neuro
27_Neuro
14.1_prlh2
24.1_Neuro
4_Neuro
36_Neuro
19_Neuro
31_Neuro
15.0_trh
13_Neuro
33_Neuro
14.0_galn
38_Neuro
23_Neuro
18_Neuro
47_Epend
6.0_galn.crhb
25_Neuro
16_Neuro
11_Neuro
6.1_Neuro
9_kiss1
49_npy.sst1.1
17_RG
7_Neuro
2_Neuro
46_Neuro
26_OPC
12_NeuGlial
40.1_th
8_NeuGlia
32_Glial
48_th2.th
1_Neuro
35.0_avp.crhb
24.0_sst1.1.nts
20_Neuro
44_oxt
10_Neuro
22_Neuro
42_Neuro
43_Micro
29_Neuro
41_nppal
35.1_avp
45_sst1.1
40.0_th
15.1_trh

### bPAC_pre_Module s09; ngenes: 60

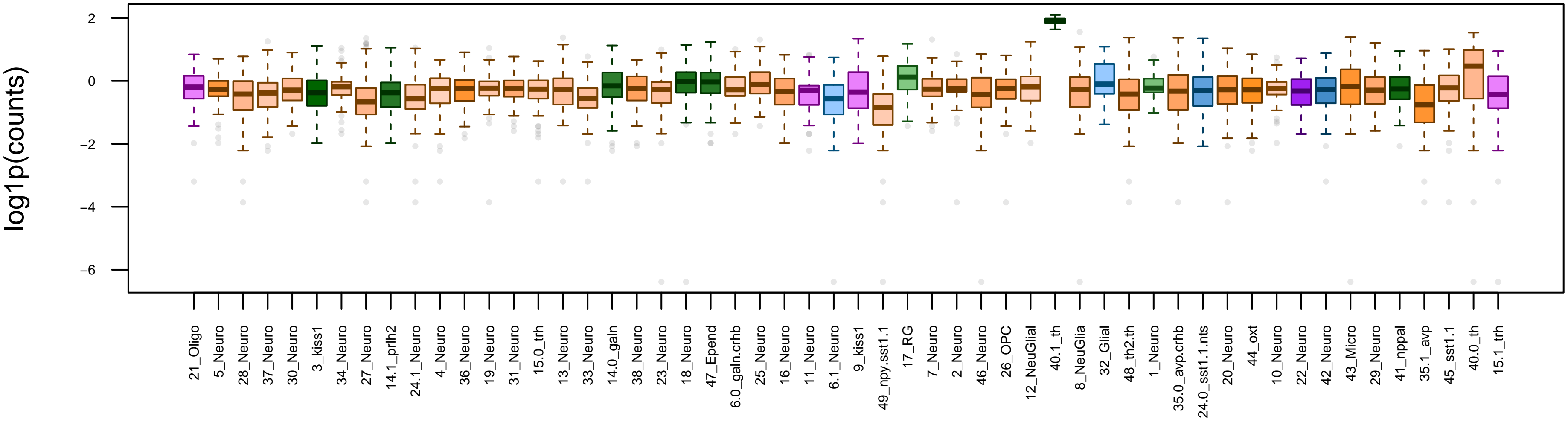

### bPAC_pre_Module s10; ngenes: 106

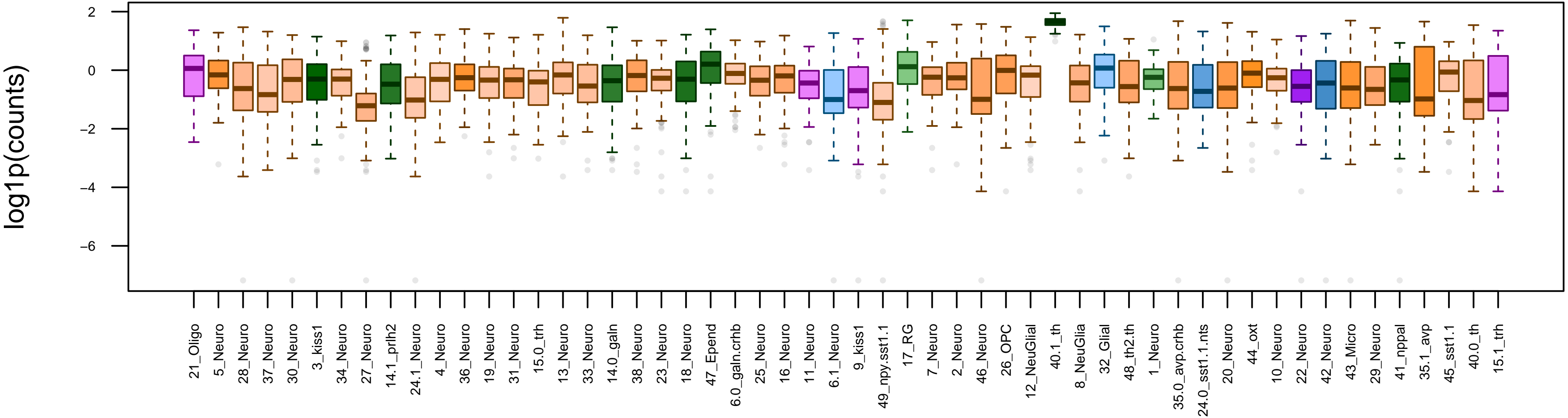

### bPAC_pre_Module s11; ngenes: 68

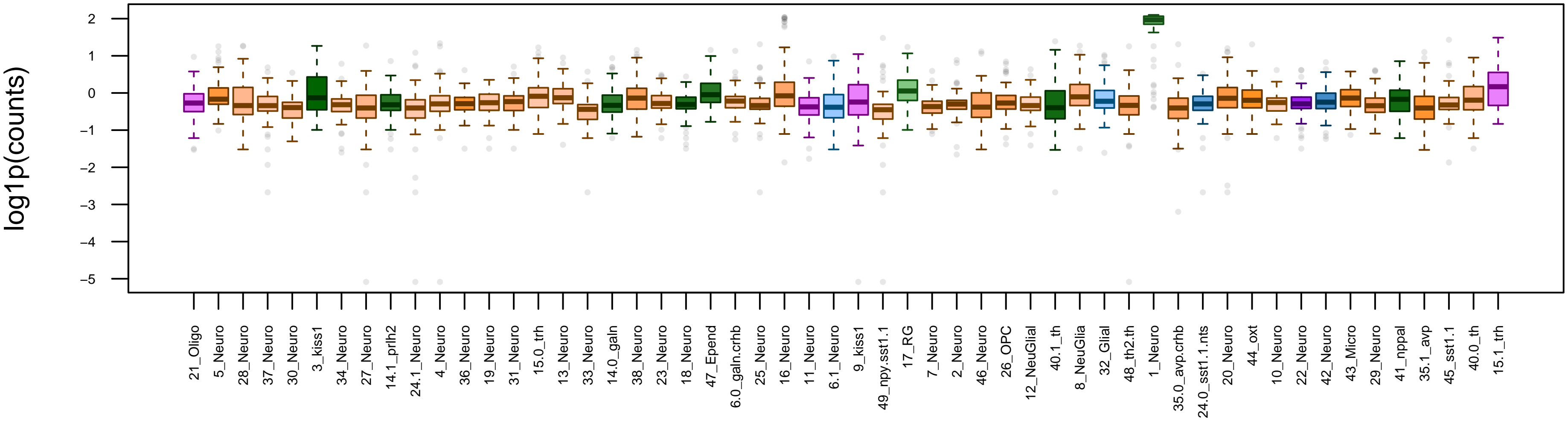

### bPAC_pre_Module s12; ngenes: 70

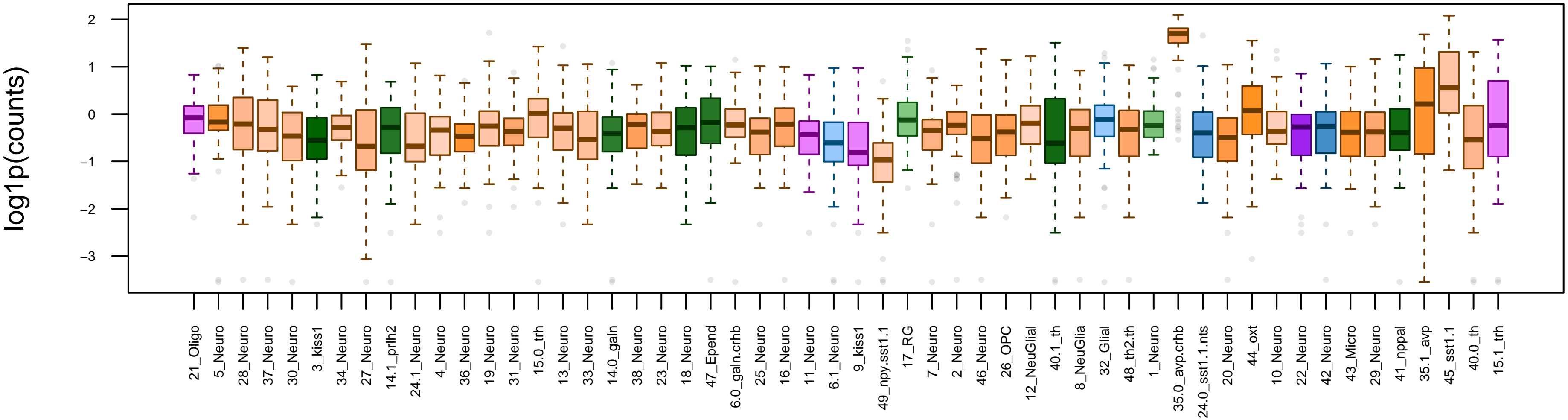

### bPAC_pre_Module s13; ngenes: 335

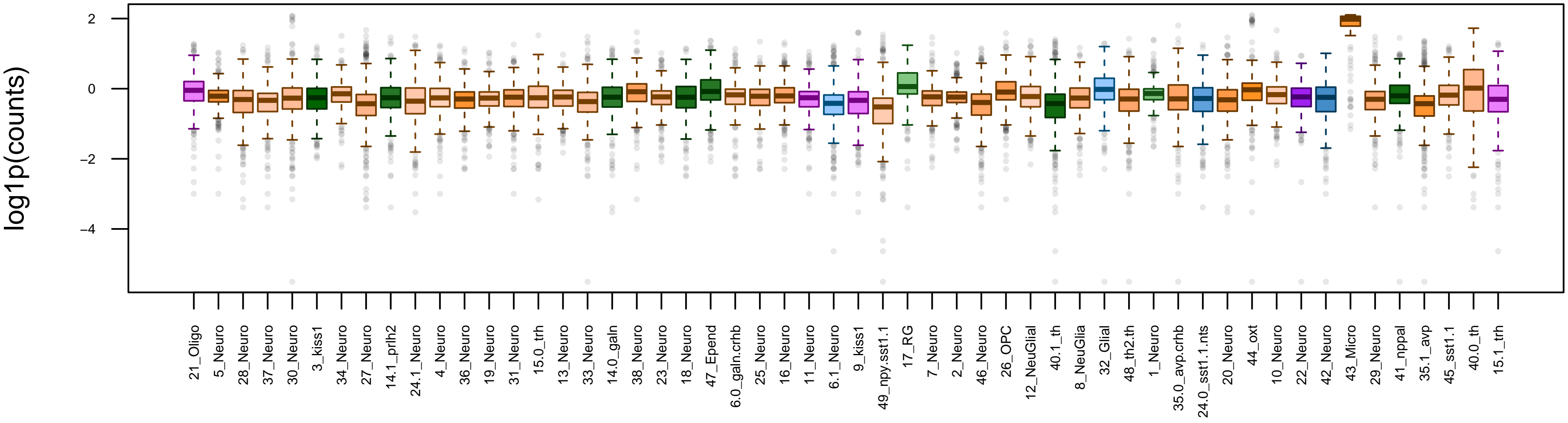

### bPAC_pre_Module s14; ngenes: 65

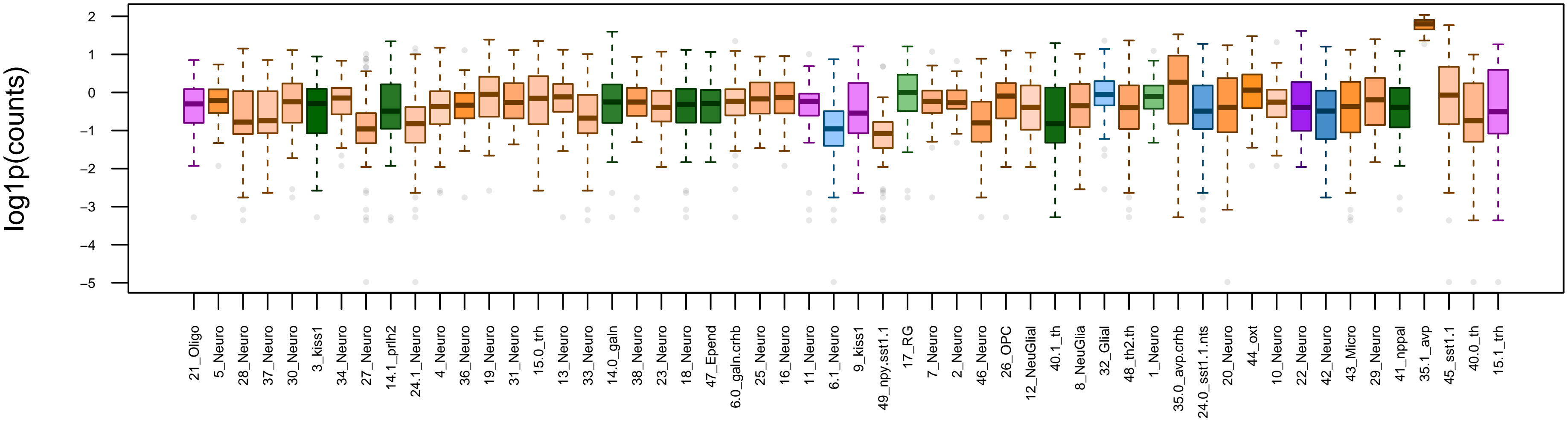

### bPAC_pre_Module s15; ngenes: 97

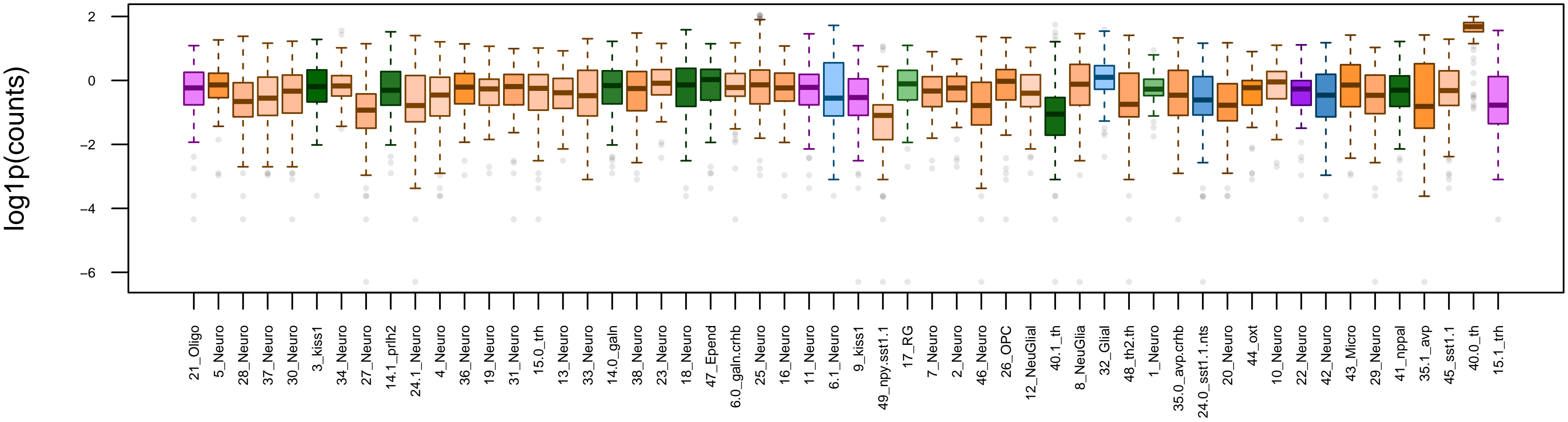

### bPAC_pre_Module m01; ngenes: 73

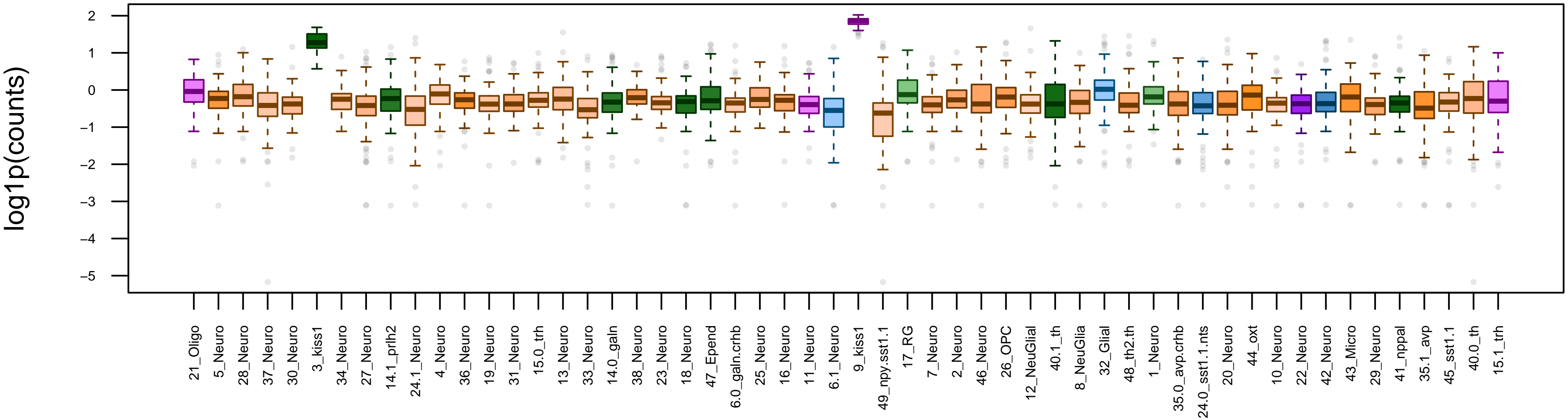

### bPAC_pre_Module m02; ngenes: 41

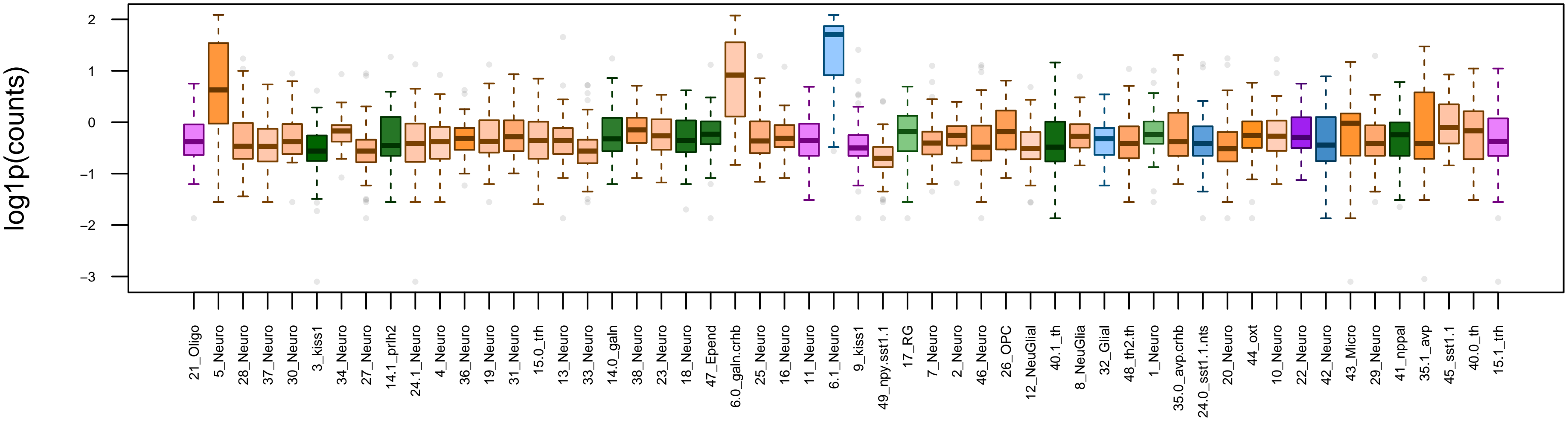

### bPAC_pre_Module m03; ngenes: 129

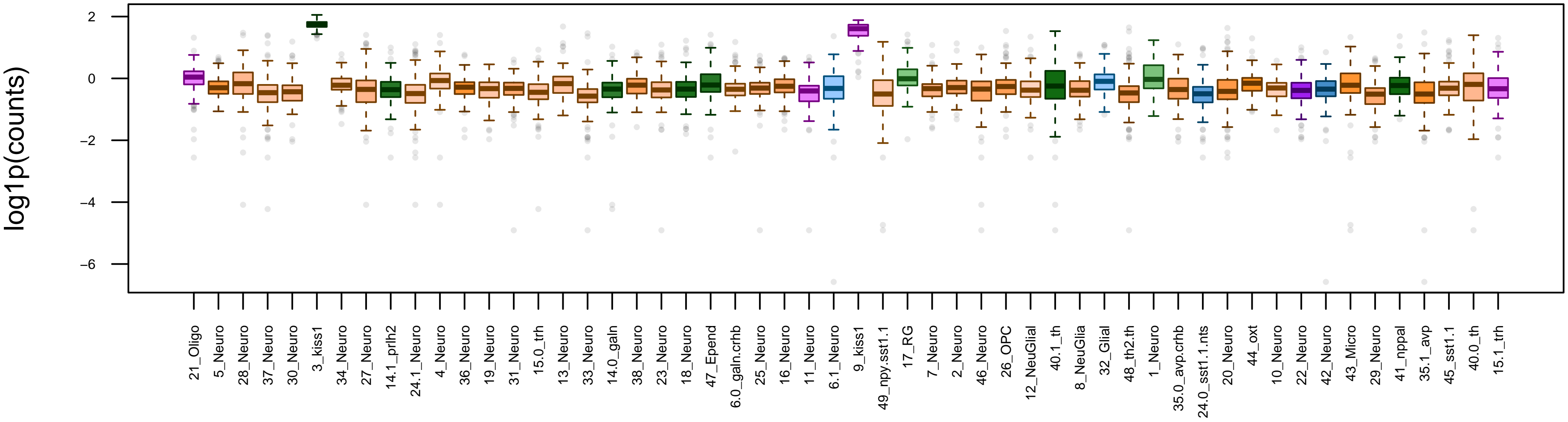

### bPAC_pre_Module m04; ngenes: 134

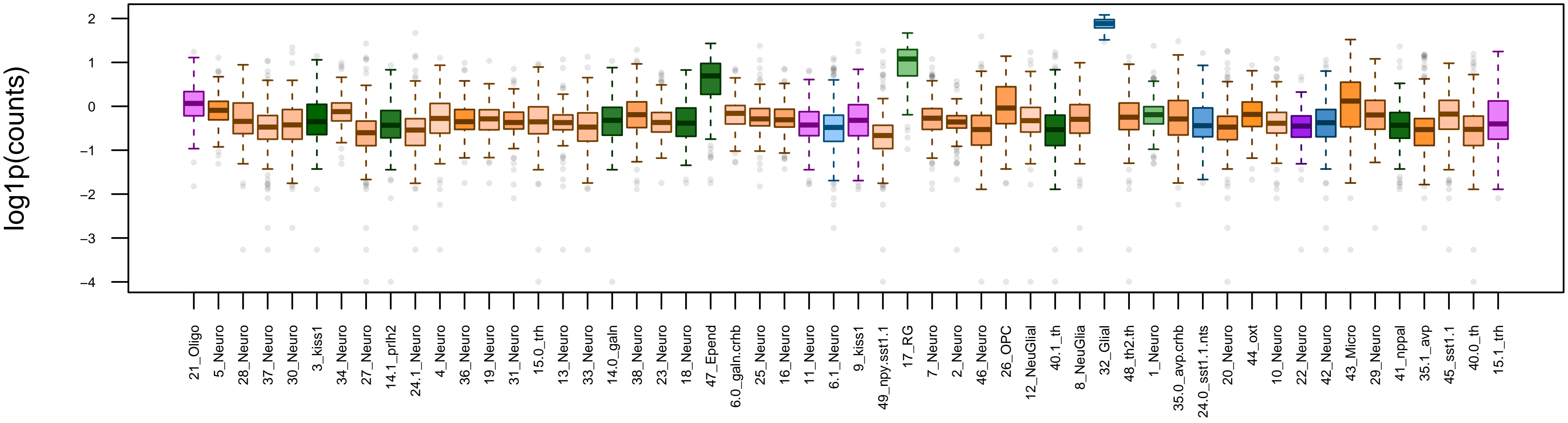

### bPAC_pre_Module m05; ngenes: 73

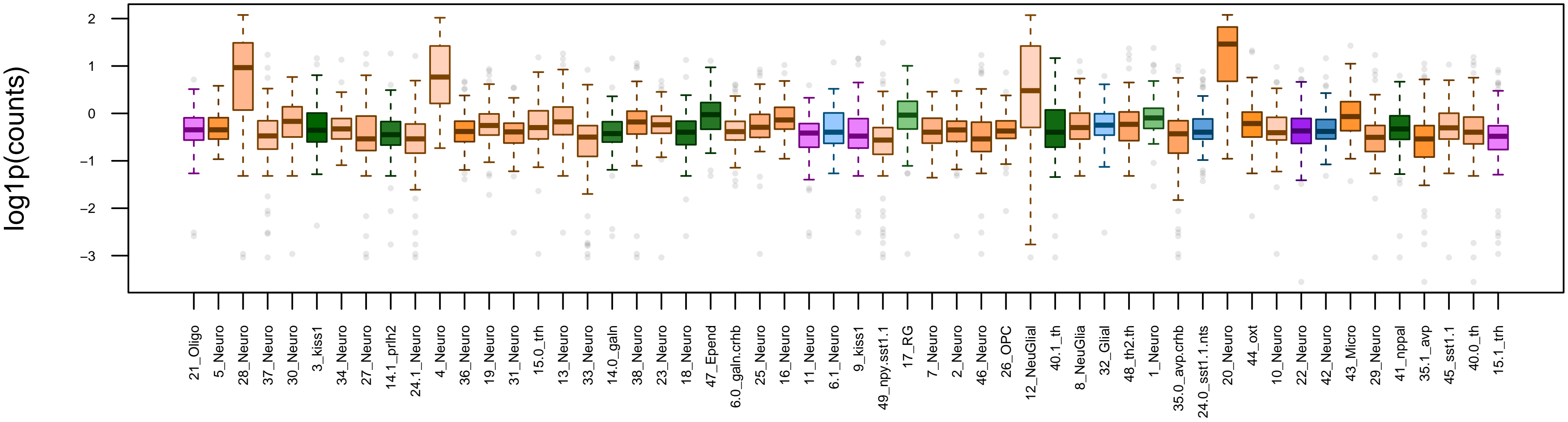

### bPAC_pre_Module m06; ngenes: 104

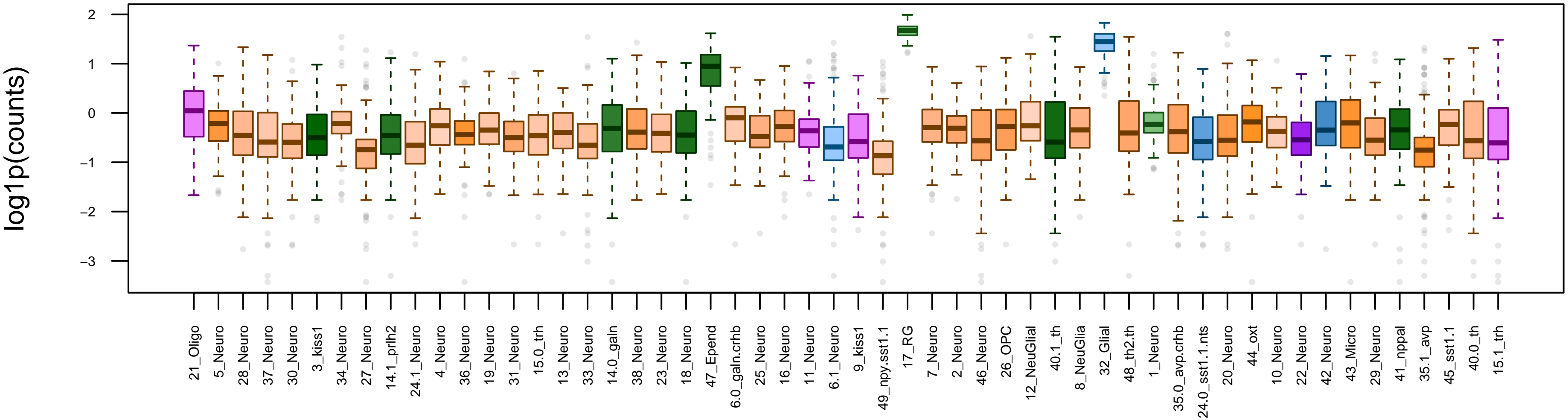

### bPAC_pre_Module m07; ngenes: 36

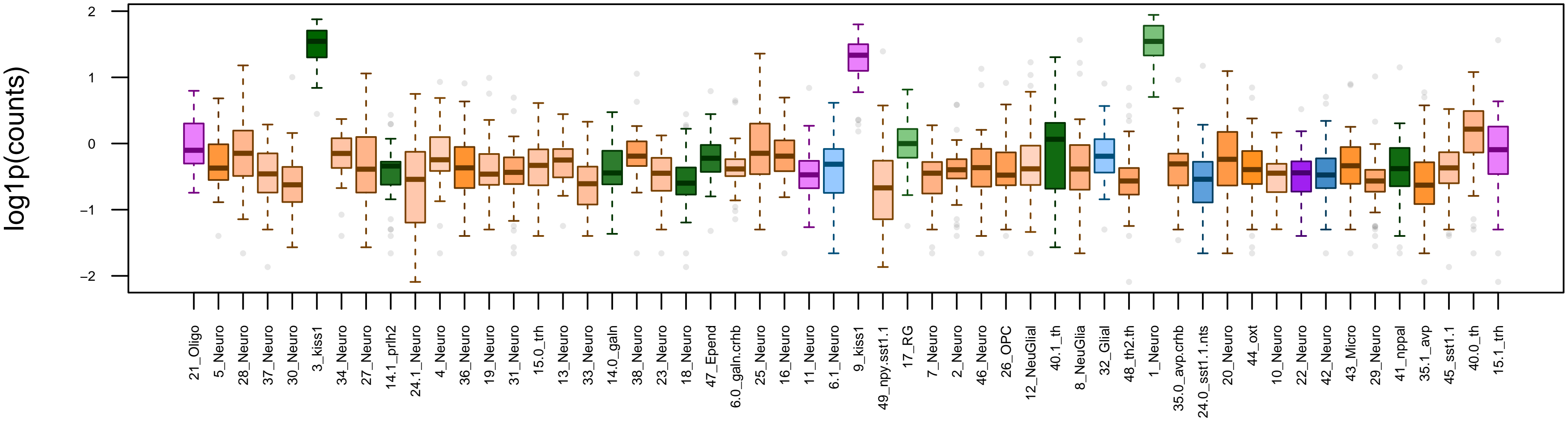

### bPAC_pre_Module m08; ngenes: 93

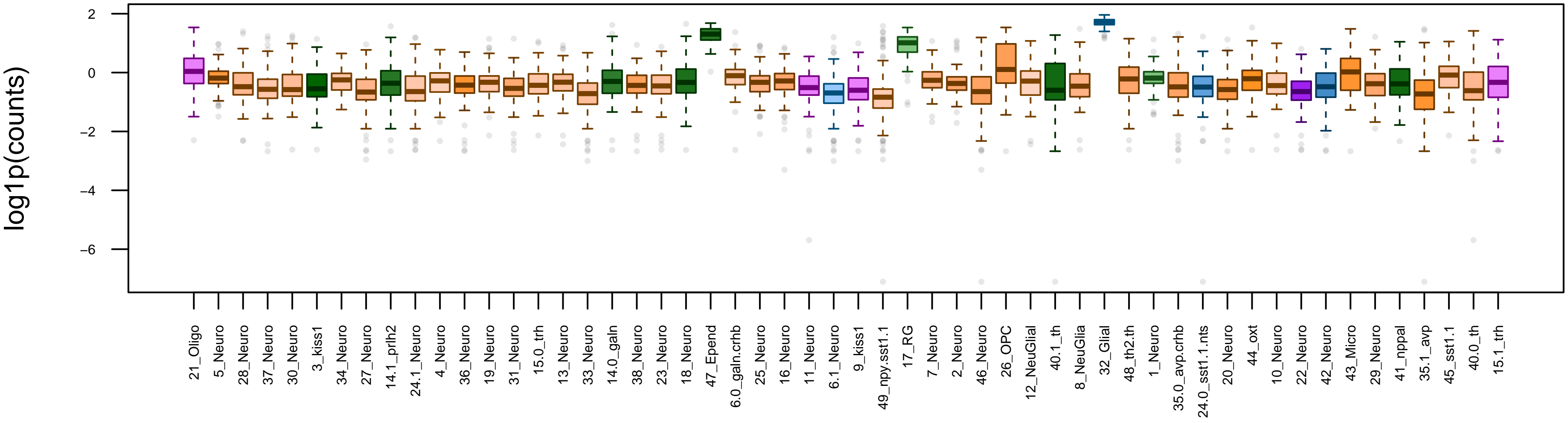

### bPAC_pre_Module m09; ngenes: 2387

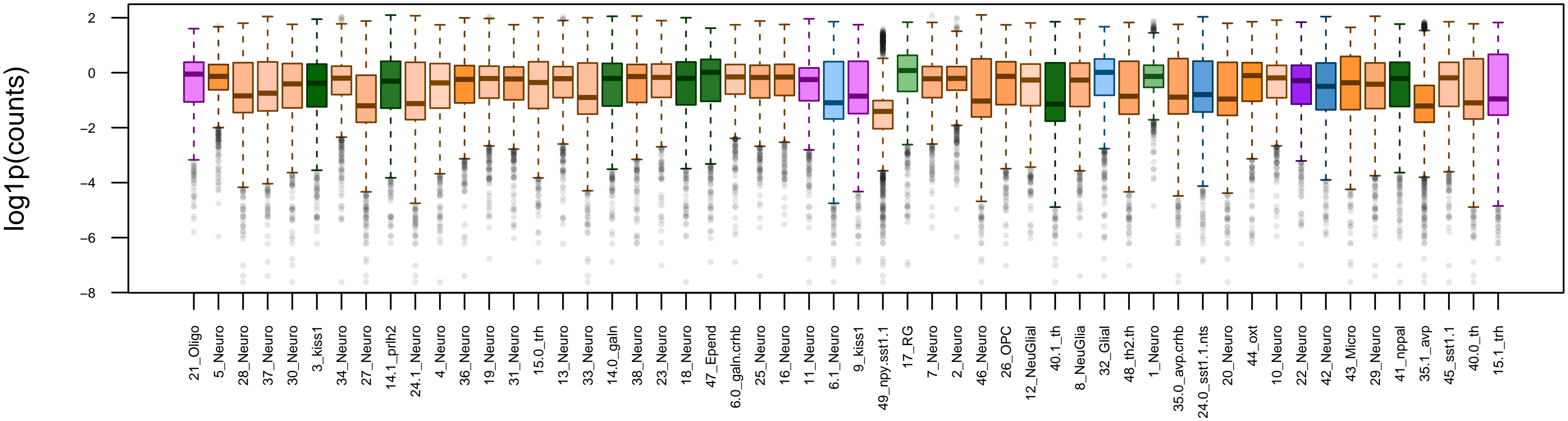

### bPAC_pre_Module m10; ngenes: 121

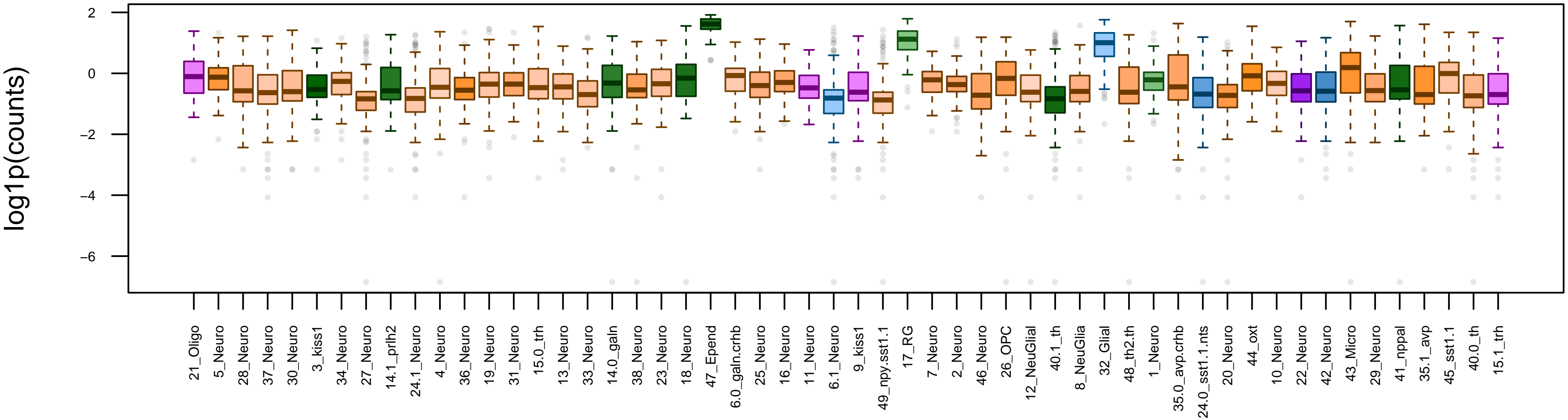

### bPAC_pre_Module m11; ngenes: 61

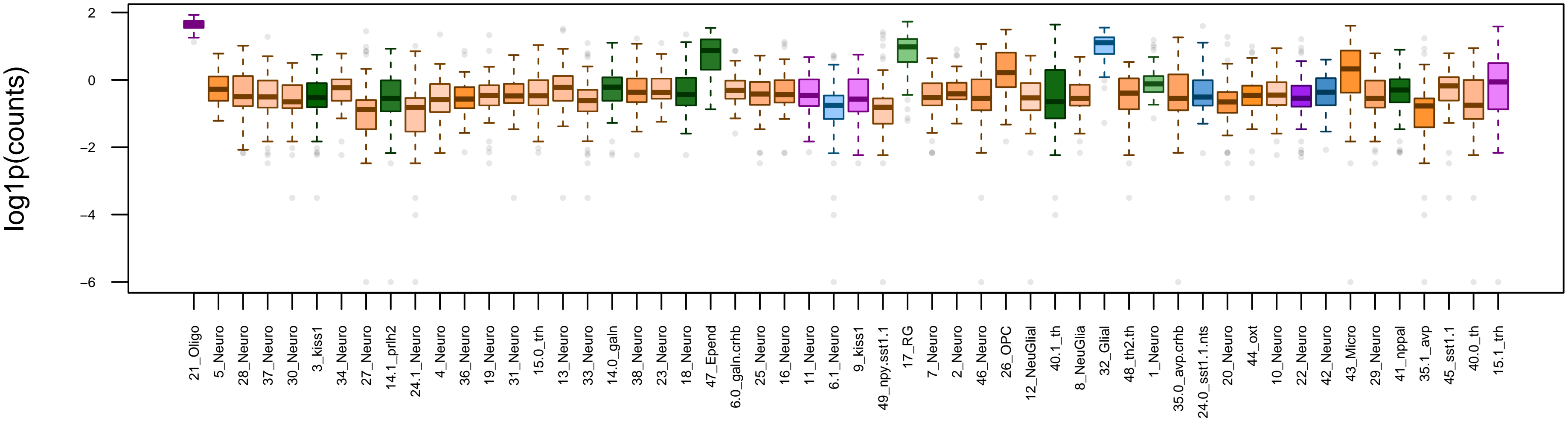

### bPAC_pre_Module m12; ngenes: 81

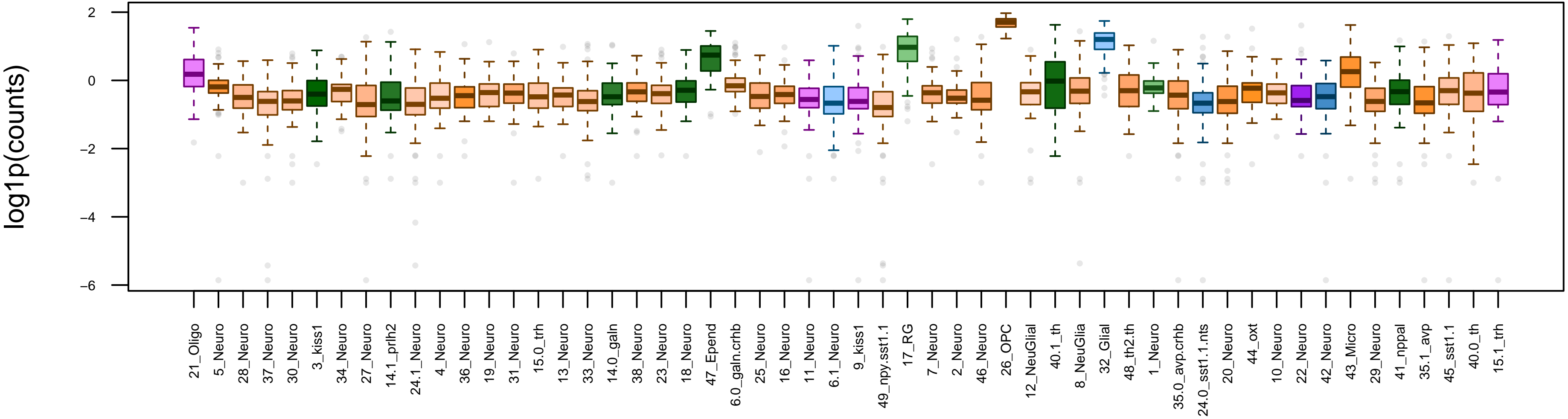

### bPAC_pre_Module m13; ngenes: 79

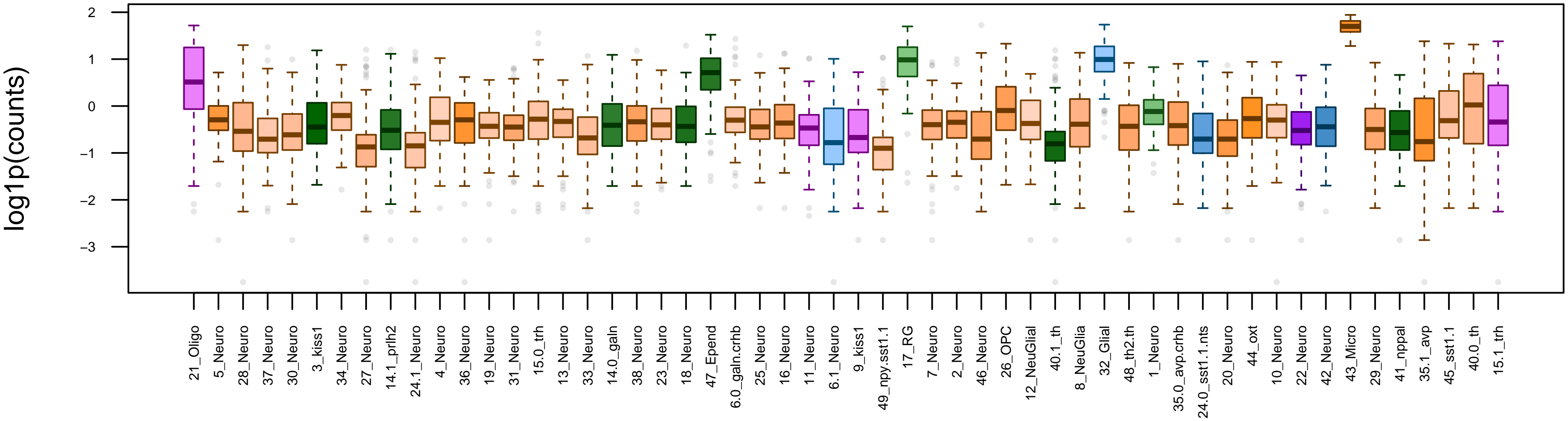

### bPAC_pre_Module m14; ngenes: 63

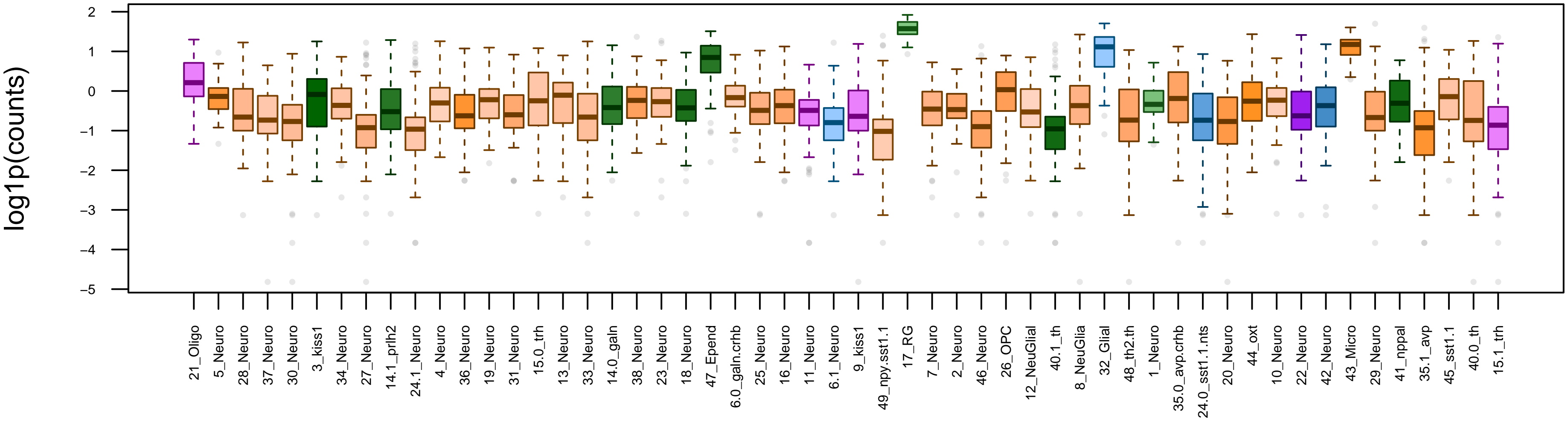

### bPAC_post_Module s01; ngenes: 119

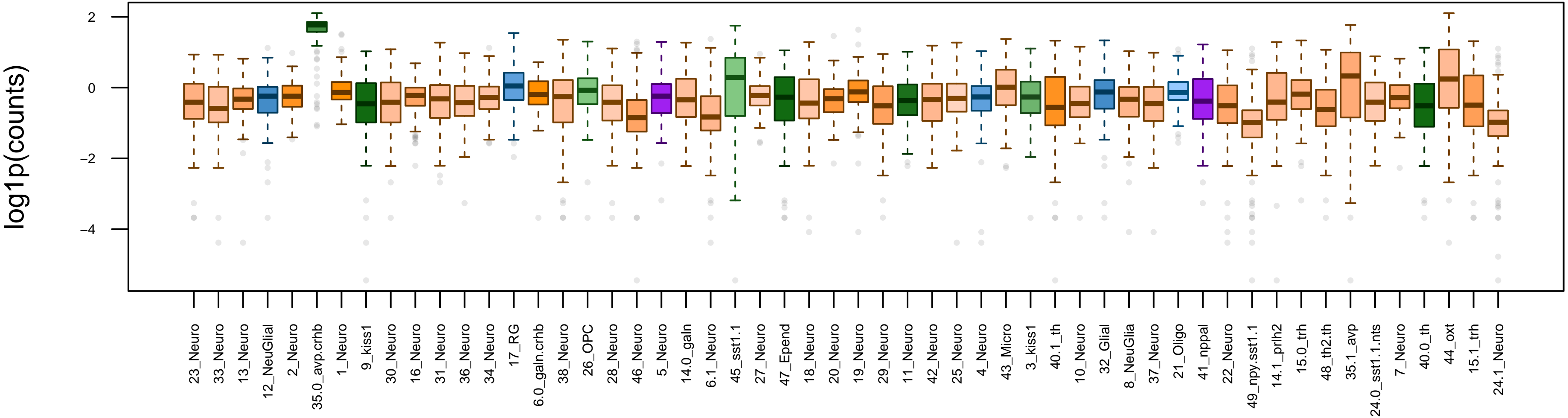

### bPAC_post_Module s02; ngenes: 55

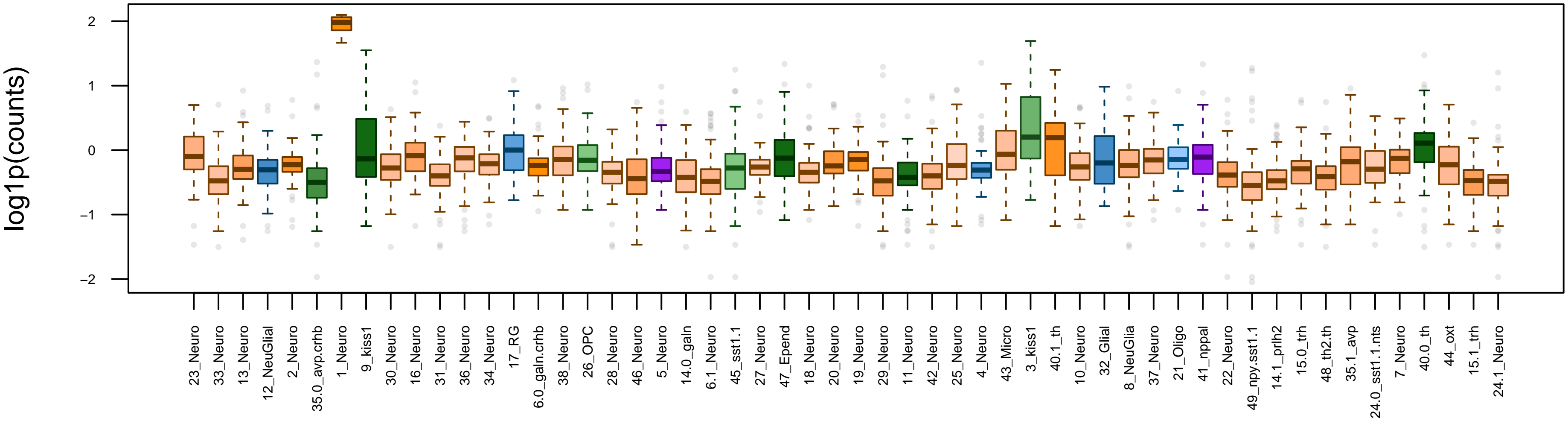

### bPAC_post_Module s03; ngenes: 33

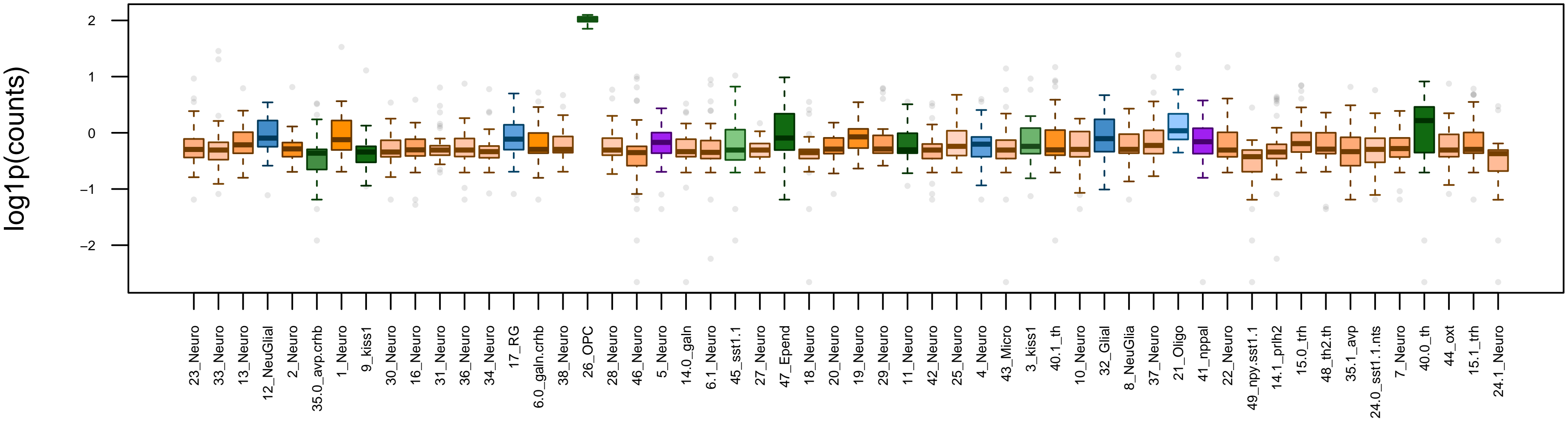

### bPAC_post_Module s04; ngenes: 35

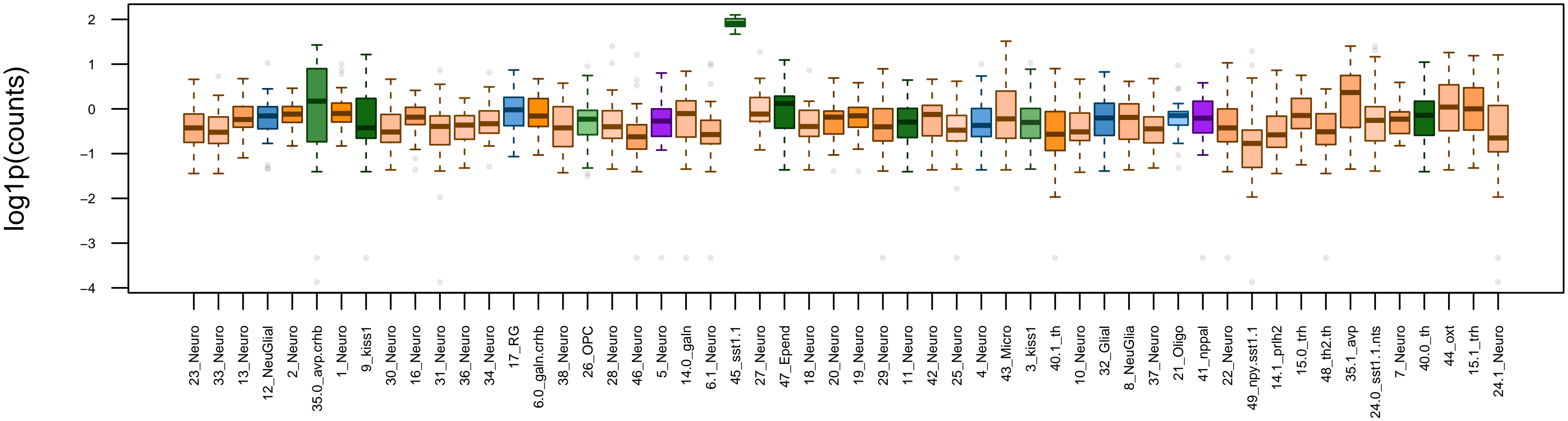

### bPAC_post_Module s05; ngenes: 130

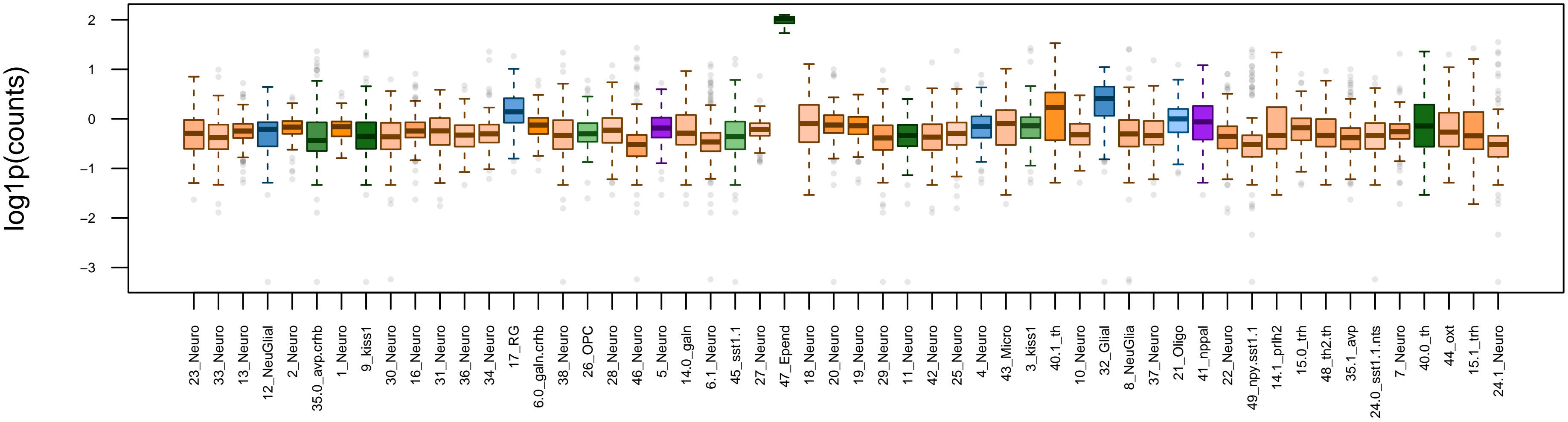

### bPAC_post_Module s06; ngenes: 162

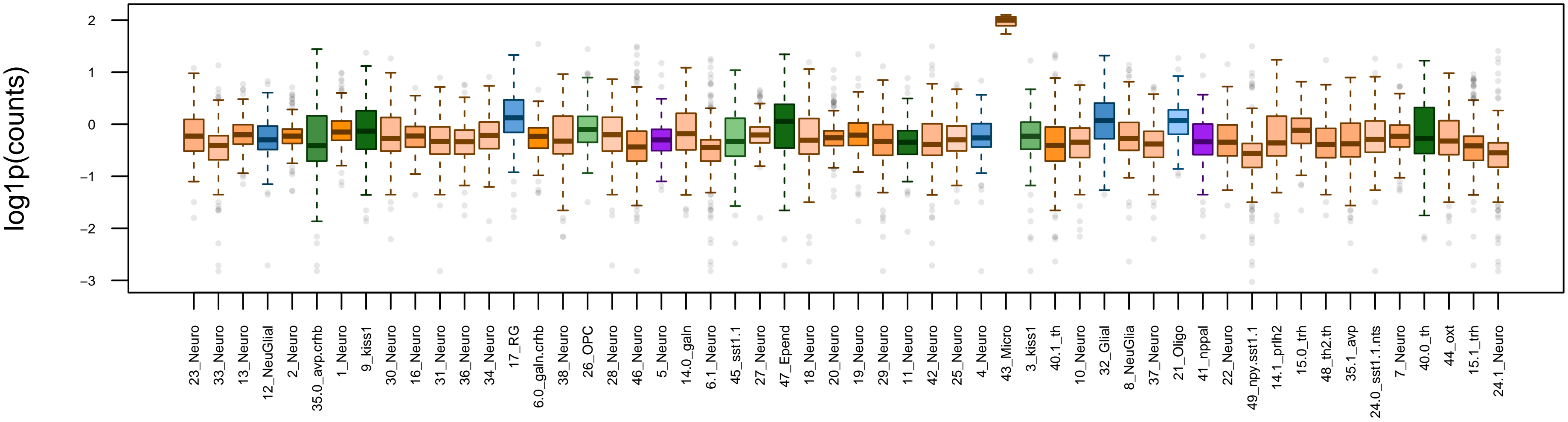

### bPAC_post_Module s07; ngenes: 60

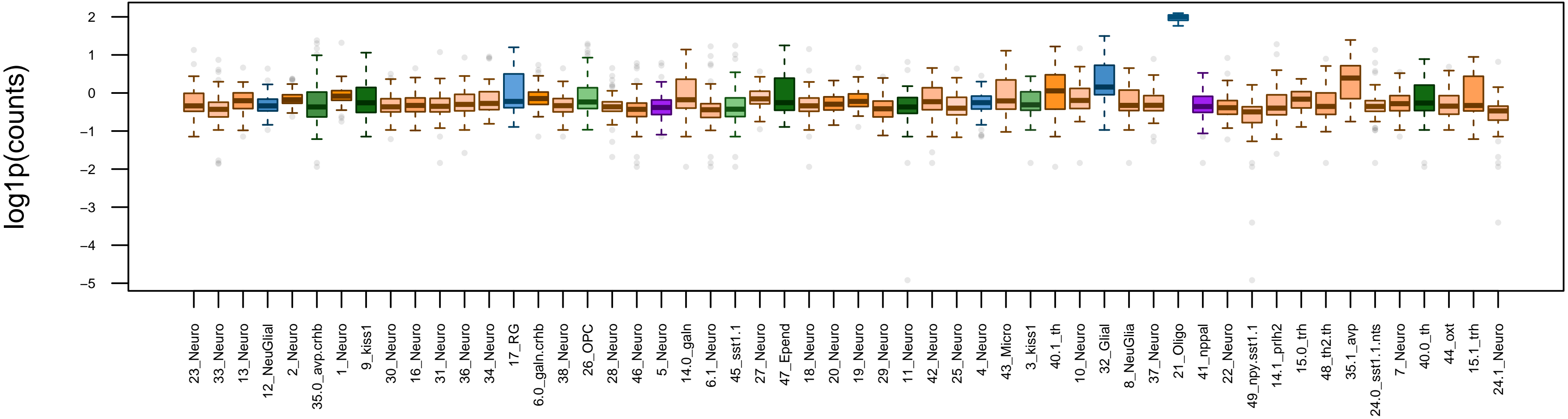

### bPAC_post_Module s08; ngenes: 114

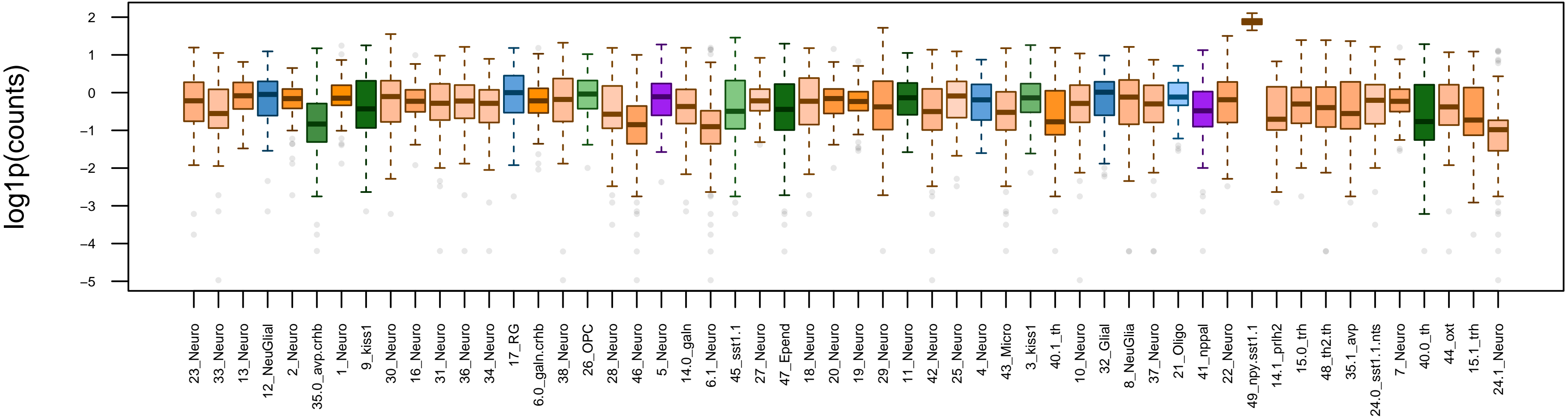

### bPAC_post_Module s09; ngenes: 58

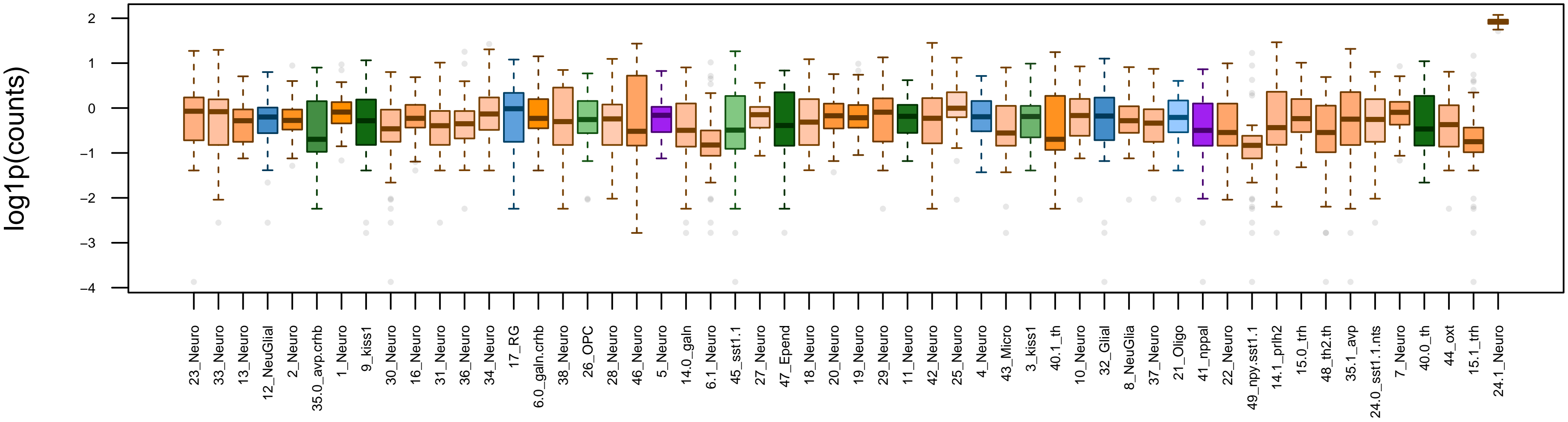

### bPAC_post_Module m01; ngenes: 37

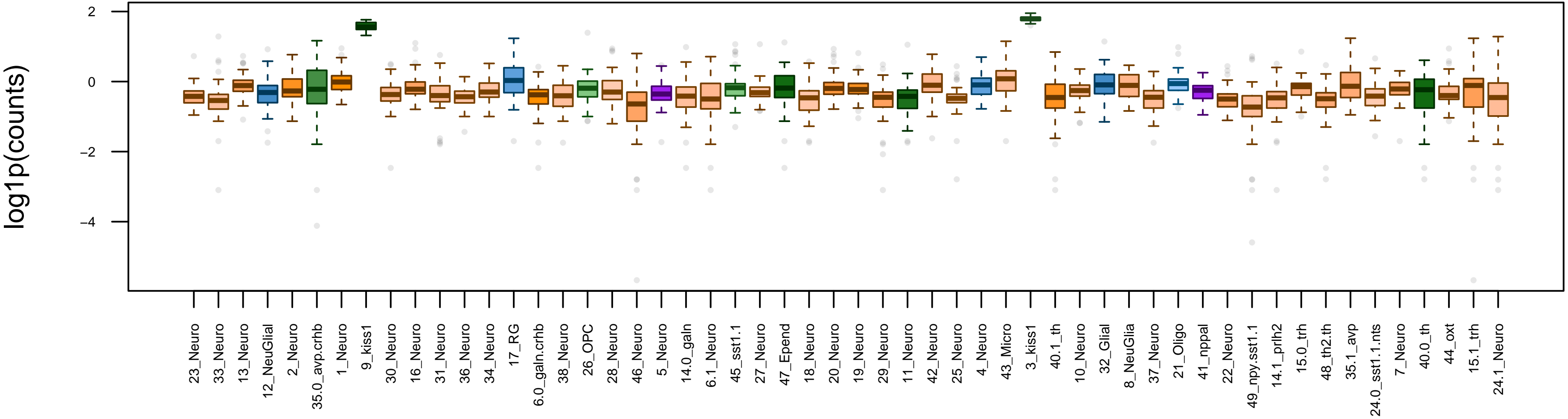

### bPAC_post_Module m02; ngenes: 66

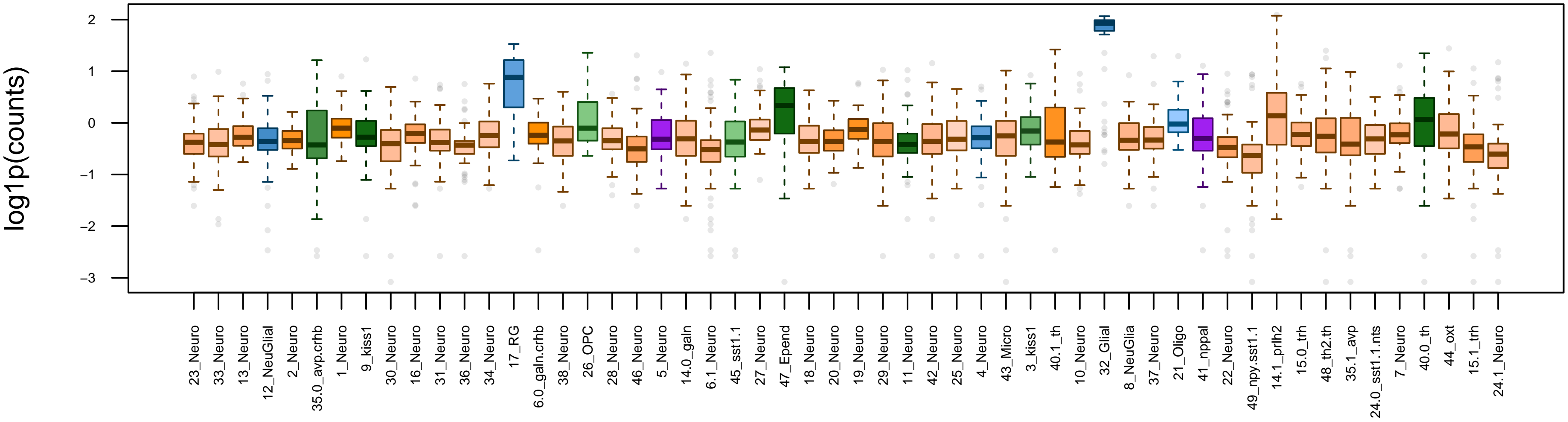

### bPAC_post_Module m03; ngenes: 58

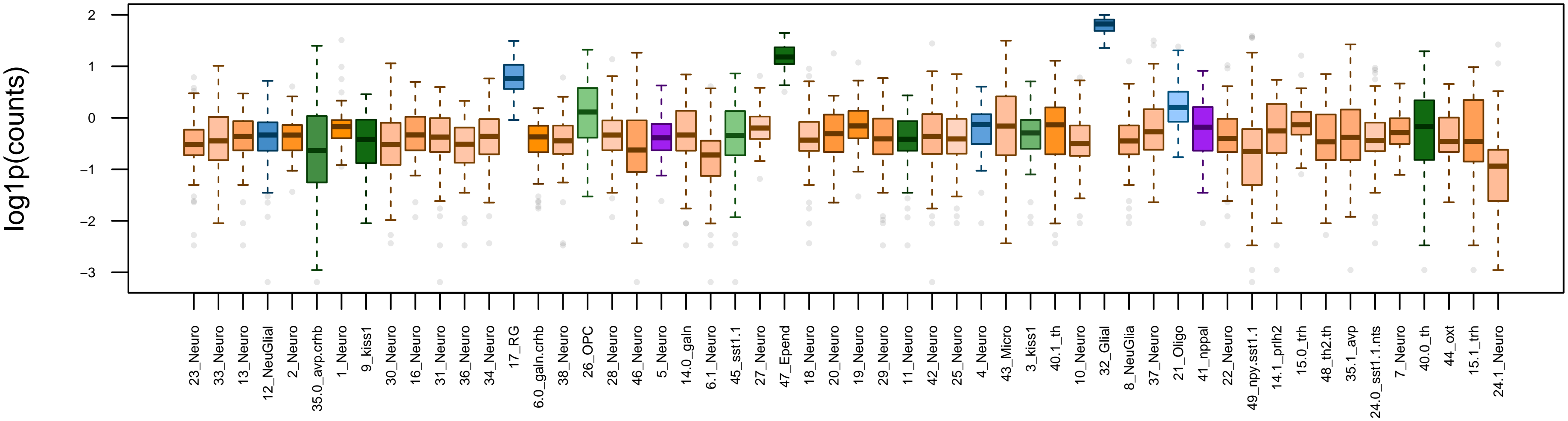

### bPAC_post_Module m04; ngenes: 42

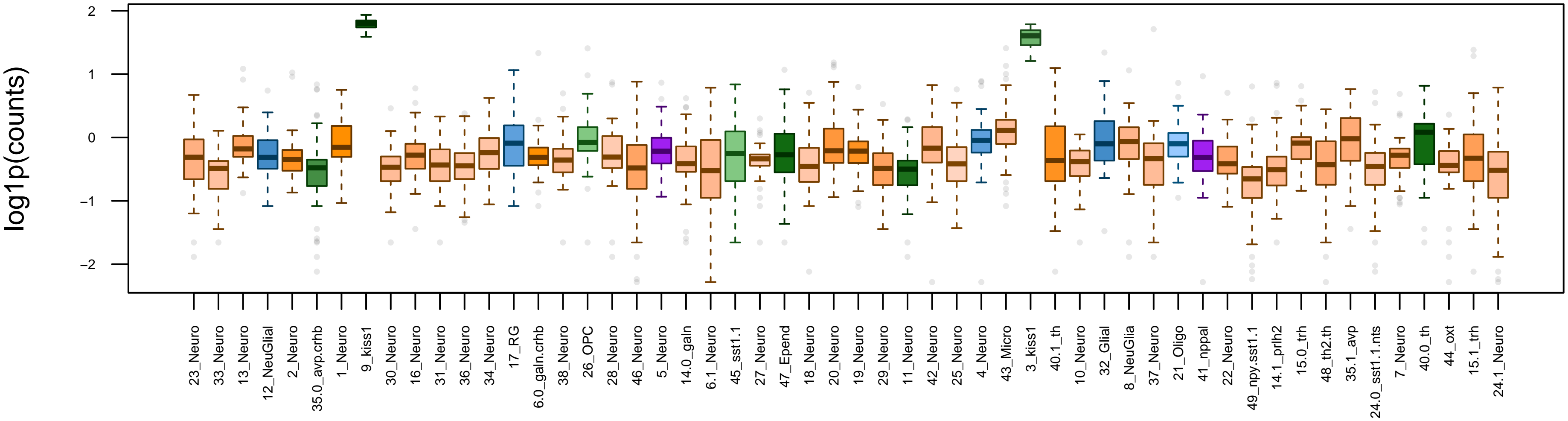

### bPAC_post_Module m05; ngenes: 44

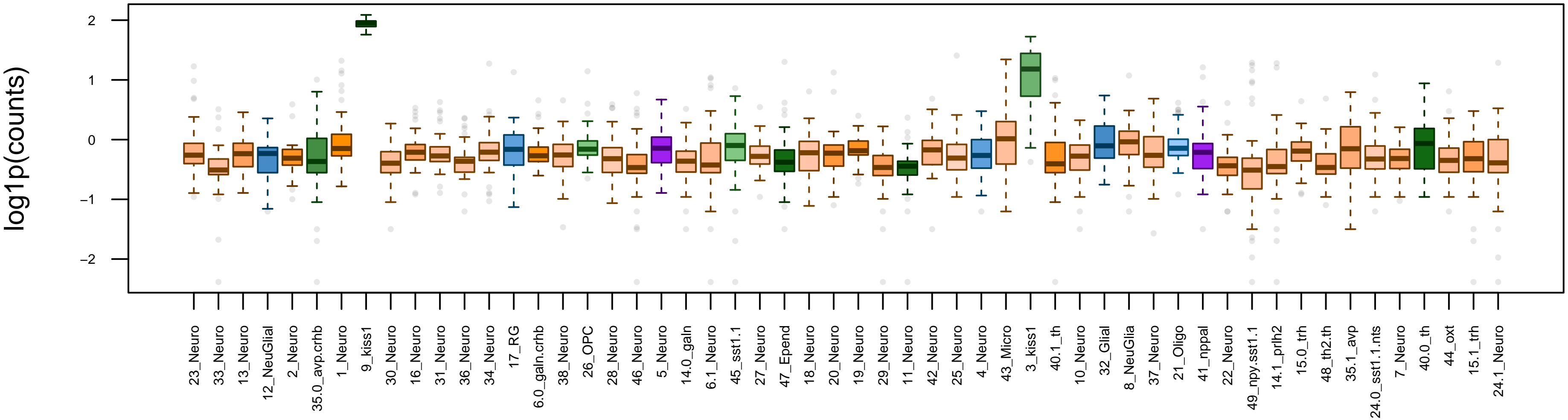

### bPAC_post_Module m06; ngenes: 42

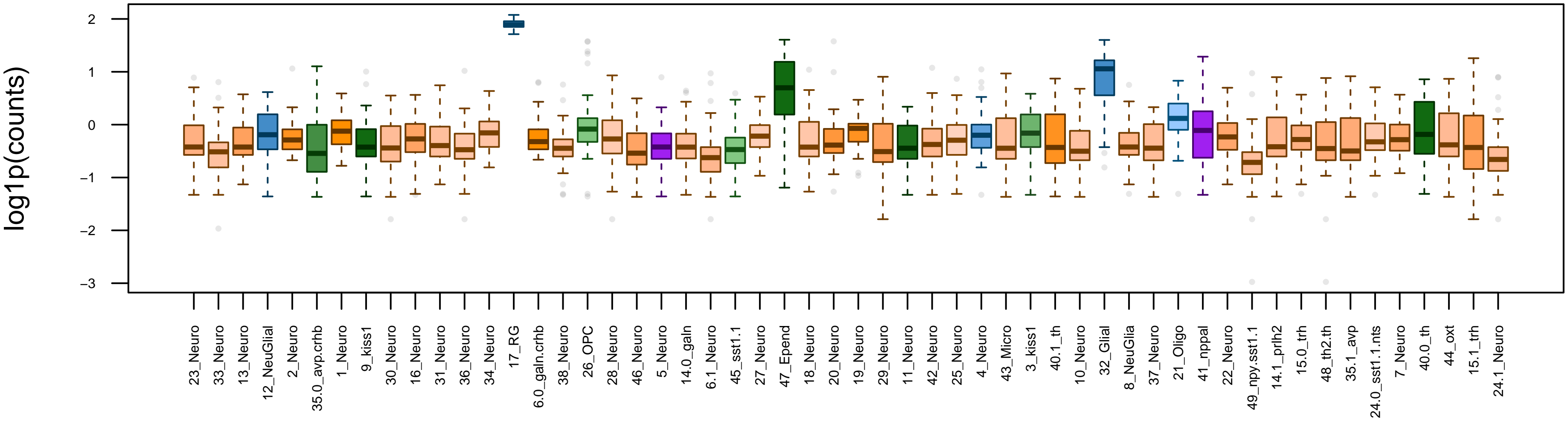

### bPAC_post_Module m07; ngenes: 3831

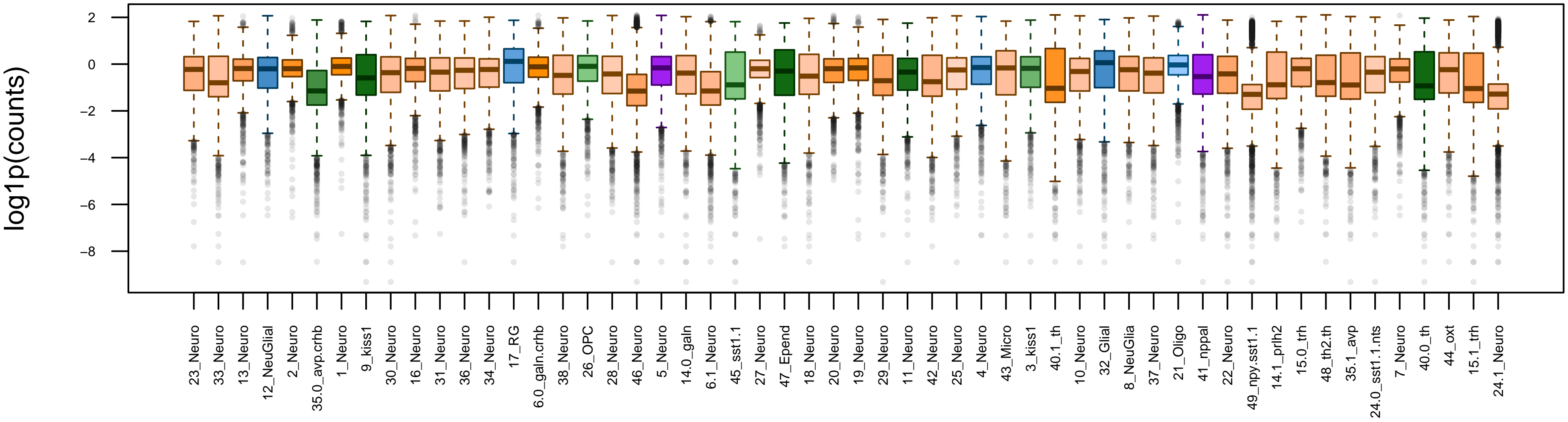

### bPAC_post_Module m08; ngenes: 44

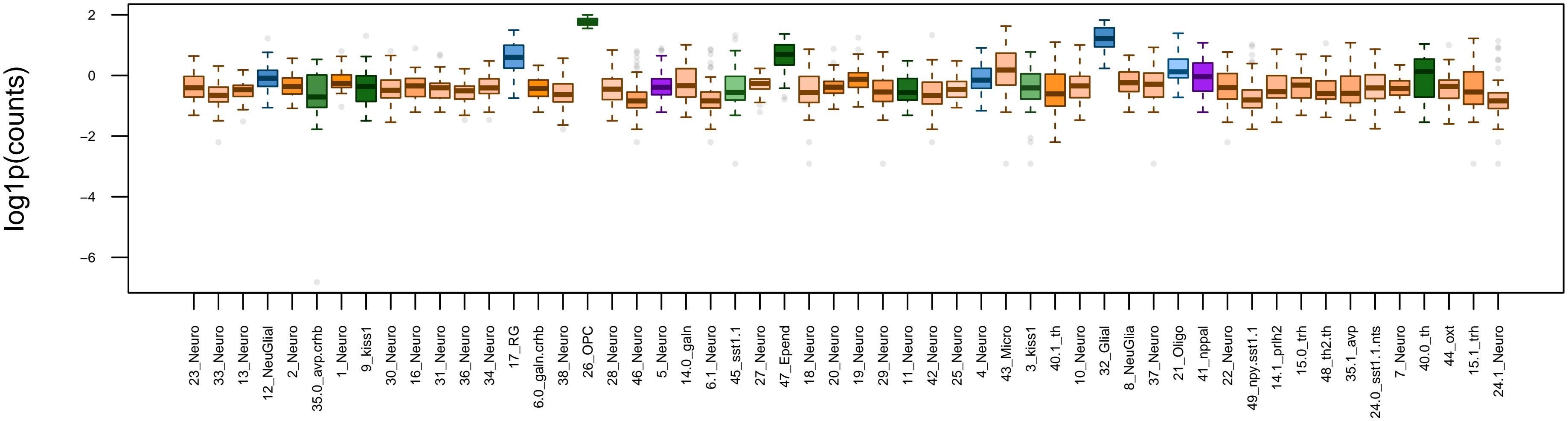

### bPAC_post_Module m09; ngenes: 75

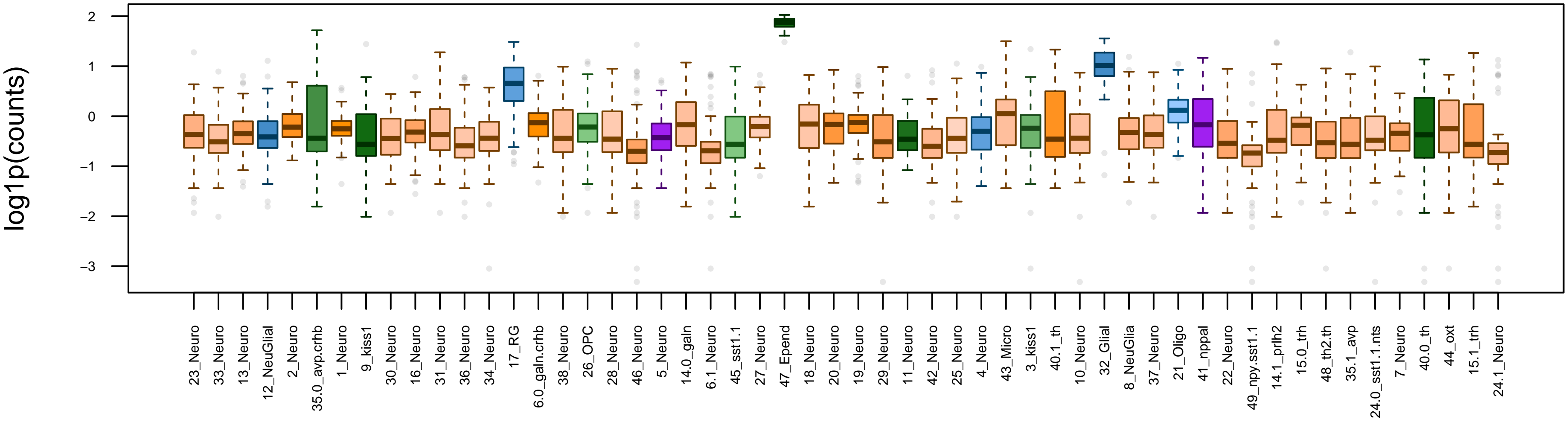

### bPAC_post_Module m10; ngenes: 50

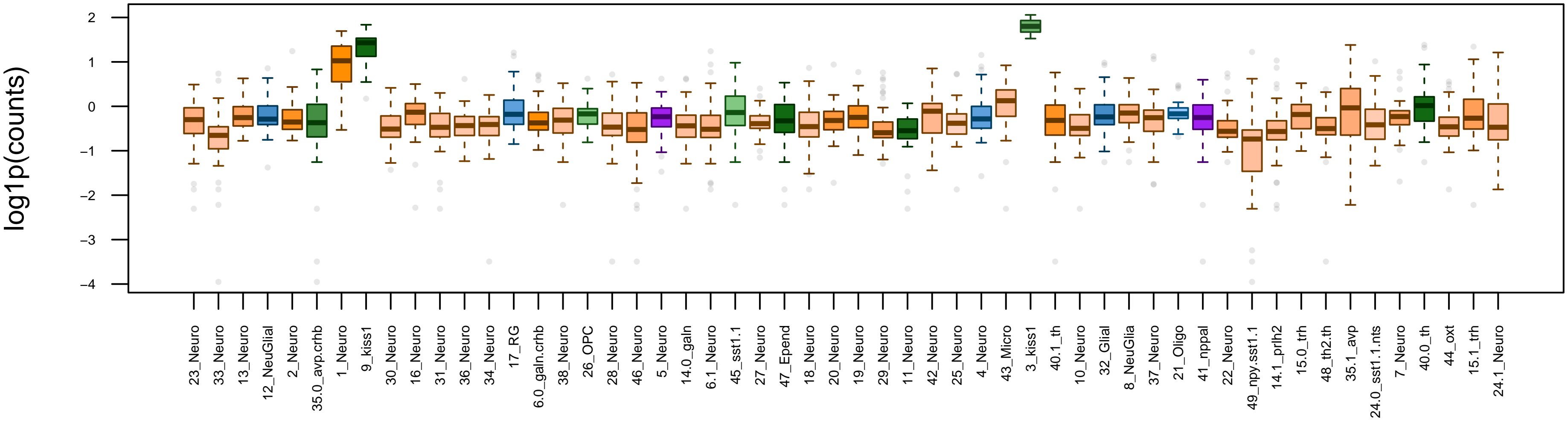

### bPAC_post_Module m11; ngenes: 47

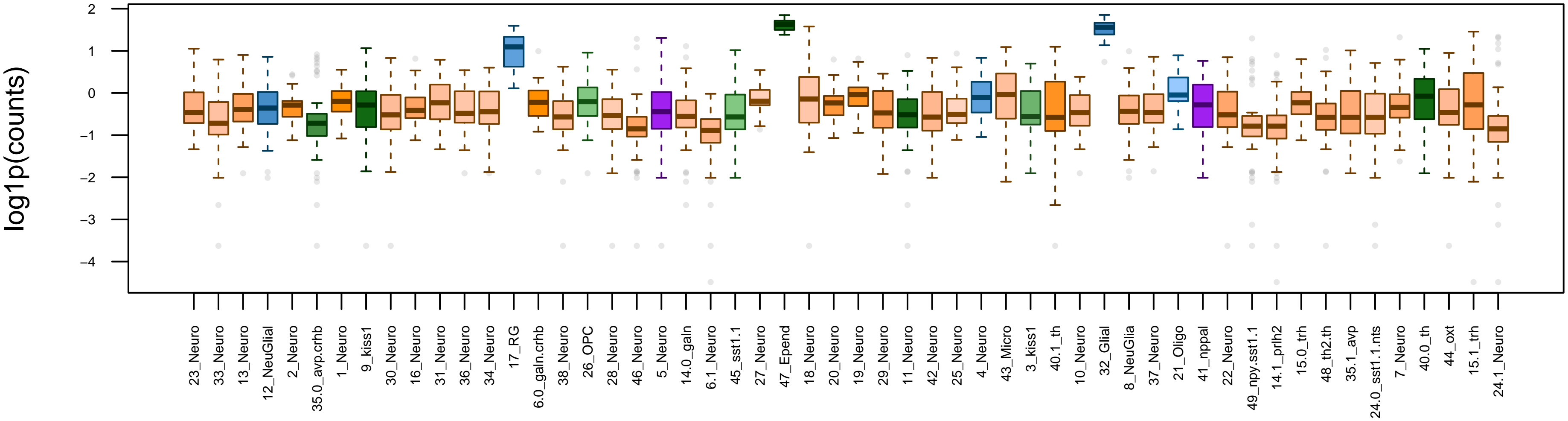

### bPAC_post_Module m12; ngenes: 37

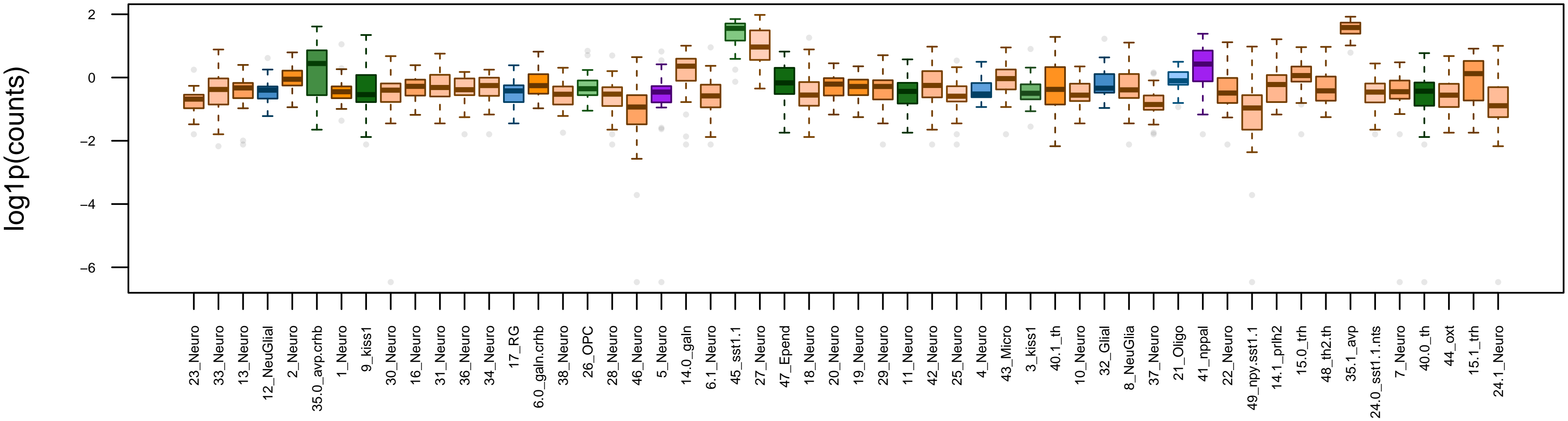

### bPAC_post_Module m13; ngenes: 59

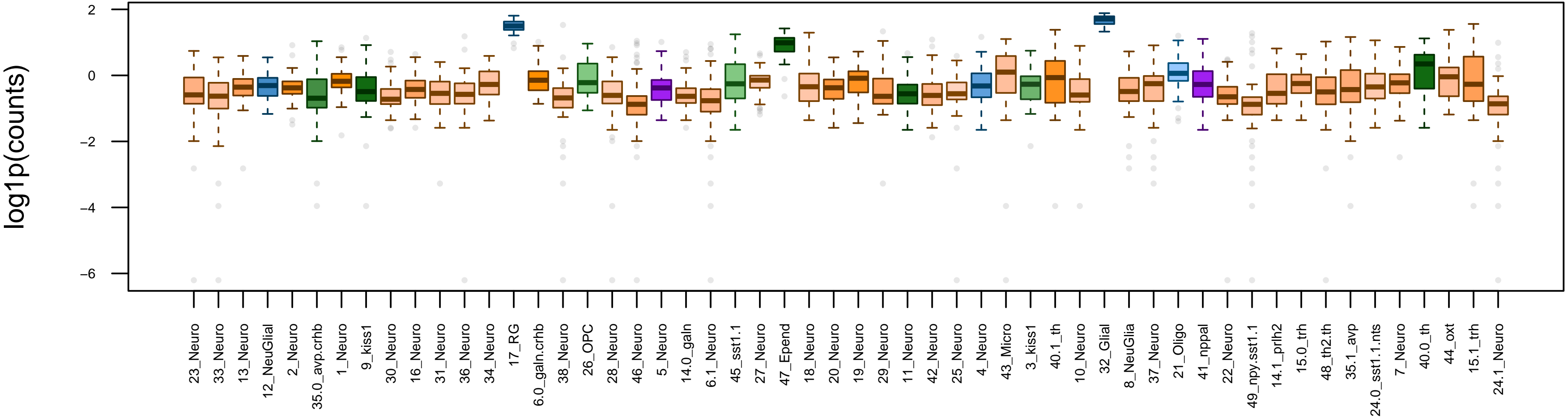
