## Supplementary material for "Developmental glucocorticoid excess latently sensitises preoptic neuroendocrine subpopulations to acute stress in adulthood": Supplementary_Data_4_GO_enrichment_AGs.pdf

GO enrichment of the aggregated gene sets (AGs)

Choi et al. Developmental glucocorticoid excess latently sensitises preoptic neuroendocrine

### 14.0_galn

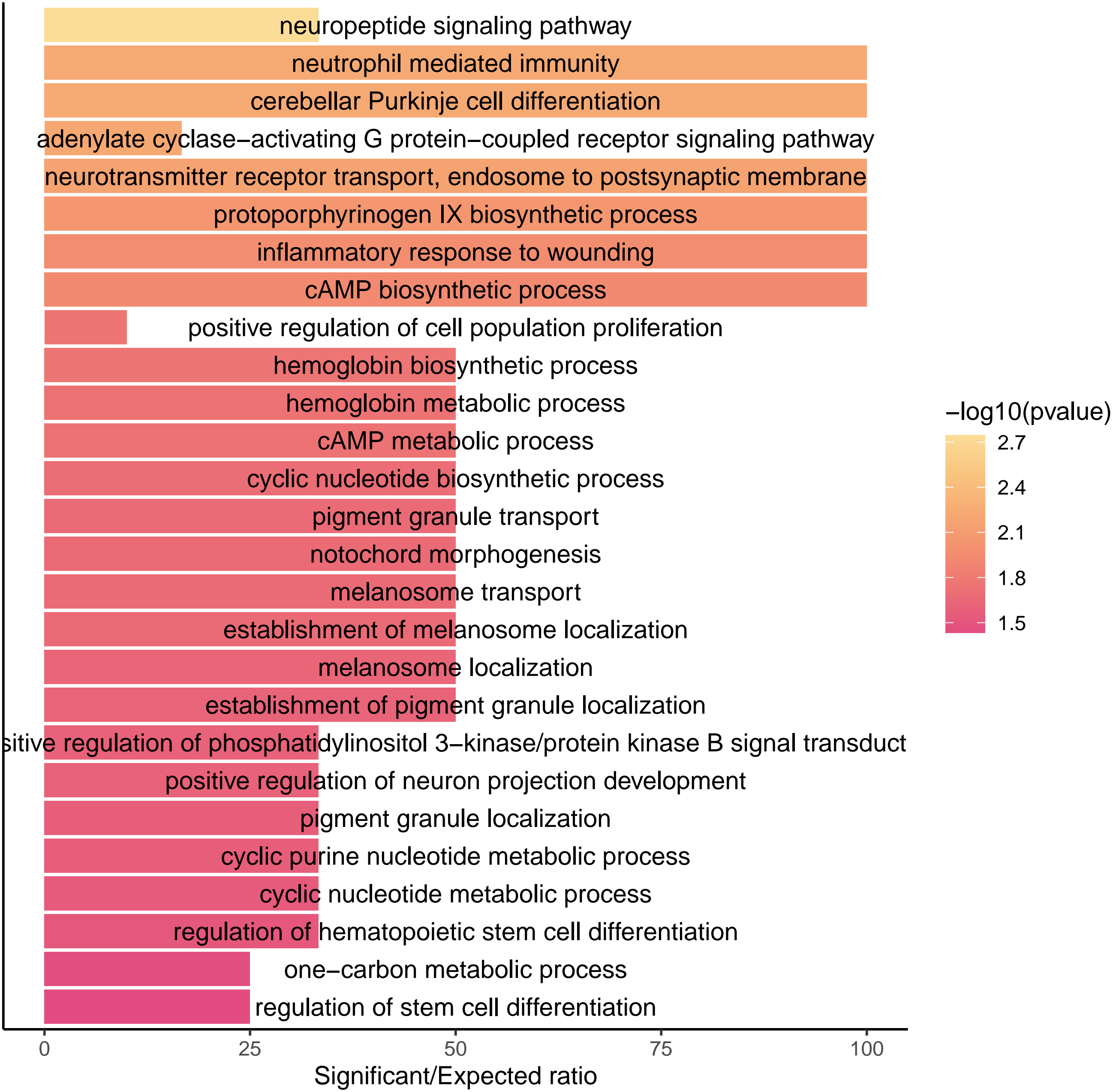

neuropeptide signaling pathway
neutrophil mediated immunity
cerebellar Purkinje cell differentiation
adenylate cyclase−activating G protein−coupled receptor signaling pathway
neurotransmitter receptor transport, endosome to postsynaptic membrane
protoporphyrinogen IX biosynthetic process
inflammatory response to wounding
cAMP biosynthetic process
positive regulation of cell population proliferation
hemoglobin biosynthetic process
hemoglobin metabolic process
cAMP metabolic process
cyclic nucleotide biosynthetic process
pigment granule transport
notochord morphogenesis
melanosome transport
establishment of melanosome localization
melanosome localization
establishment of pigment granule localization
sitive regulation of phosphatidylinositol 3−kinase/protein kinase B signal transduct
positive regulation of neuron projection development
pigment granule localization
cyclic purine nucleotide metabolic process
cyclic nucleotide metabolic process
regulation of hematopoietic stem cell differentiation
one−carbon metabolic process
regulation of stem cell differentiation
0
25
50
75
100
Significant/Expected ratio
−log10(pvalue)
2.7
2.4
2.1
1.8
1.5

# 17_RG

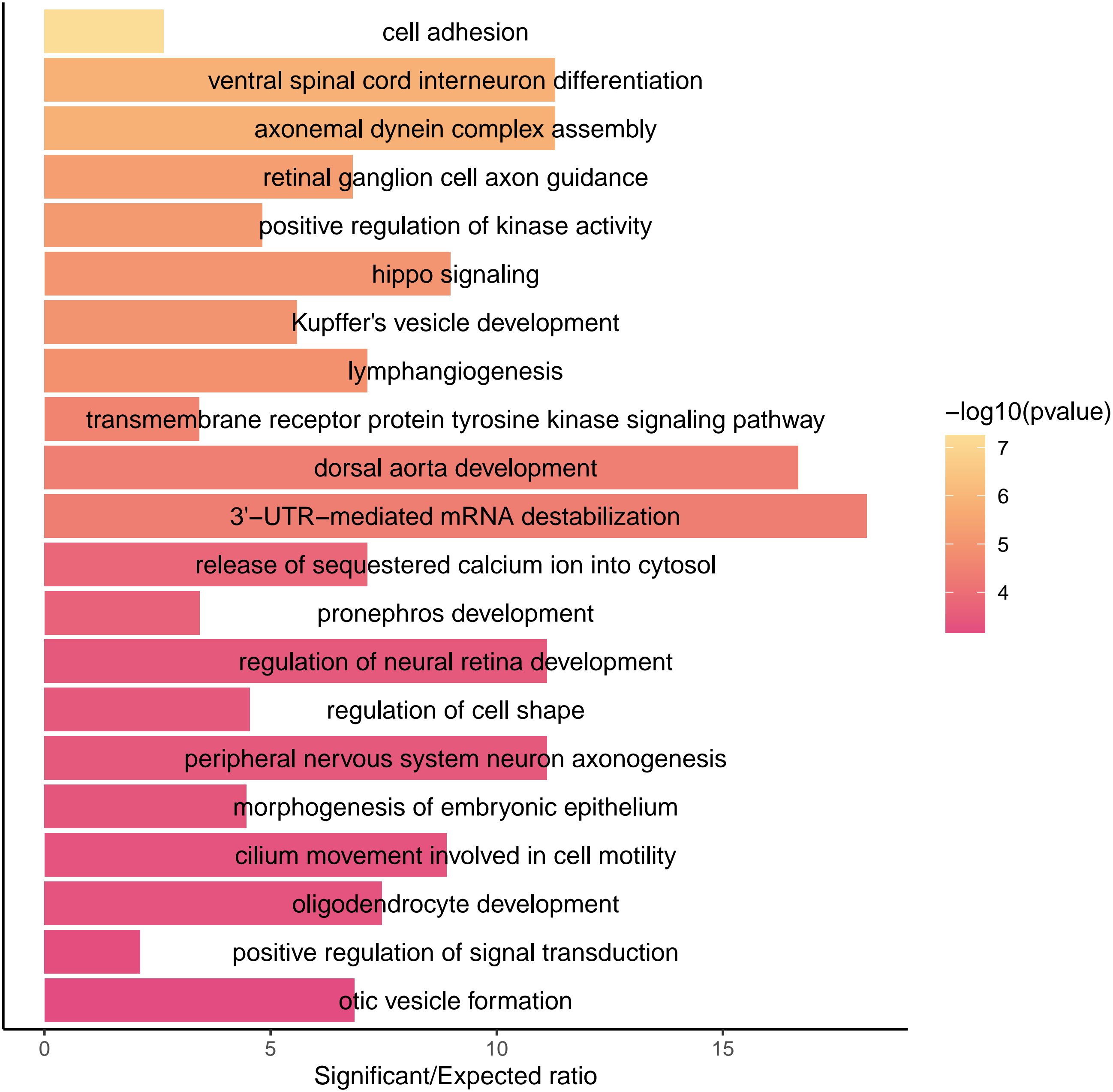

cell adhesion
ventral spinal cord interneuron differentiation
axonemal dynein complex assembly
retinal ganglion cell axon guidance
positive regulation of kinase activity
hippo signaling
Kupffer's vesicle development
lymphangiogenesis
transmembrane receptor protein tyrosine kinase signaling pathway
dorsal aorta development
3'−UTR−mediated mRNA destabilization
release of sequestered calcium ion into cytosol
pronephros development
regulation of neural retina development
regulation of cell shape
peripheral nervous system neuron axonogenesis
morphogenesis of embryonic epithelium
cilium movement involved in cell motility
oligodendrocyte development
positive regulation of signal transduction
otic vesicle formation
0
5
10
15
Significant/Expected ratio
−log10(pvalue)
7
6
5
4

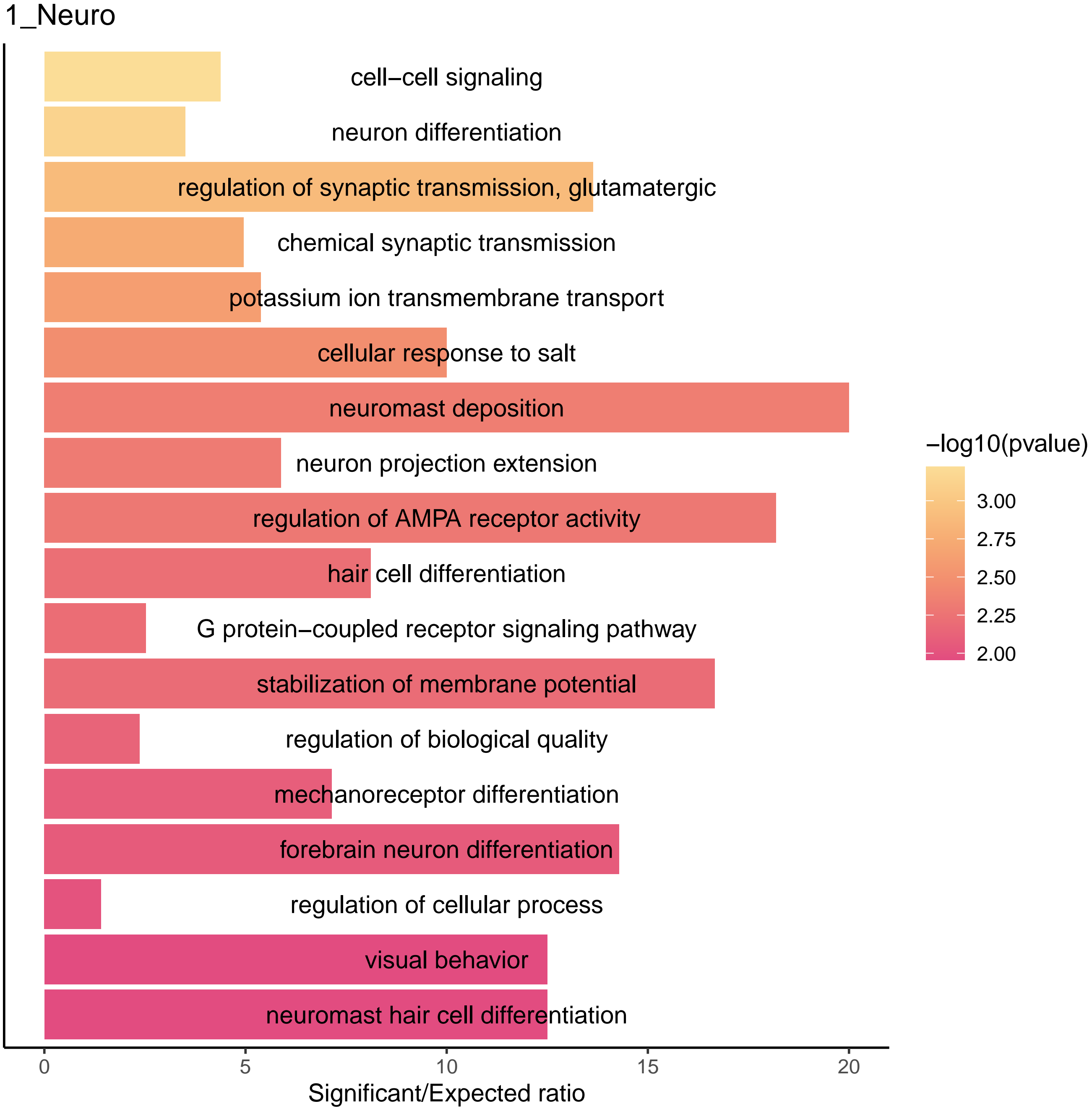

1_Neuro
cell−cell signaling
neuron differentiation
regulation of synaptic transmission, glutamatergic
chemical synaptic transmission
potassium ion transmembrane transport
cellular response to salt
neuromast deposition
neuron projection extension
regulation of AMPA receptor activity
hair cell differentiation
G protein−coupled receptor signaling pathway
stabilization of membrane potential
regulation of biological quality
mechanoreceptor differentiation
forebrain neuron differentiation
regulation of cellular process
visual behavior
neuromast hair cell differentiation
0
5
10
15
20
Significant/Expected ratio
−log10(pvalue)
3.00
2.75
2.50
2.25
2.00

### 20_Neuro

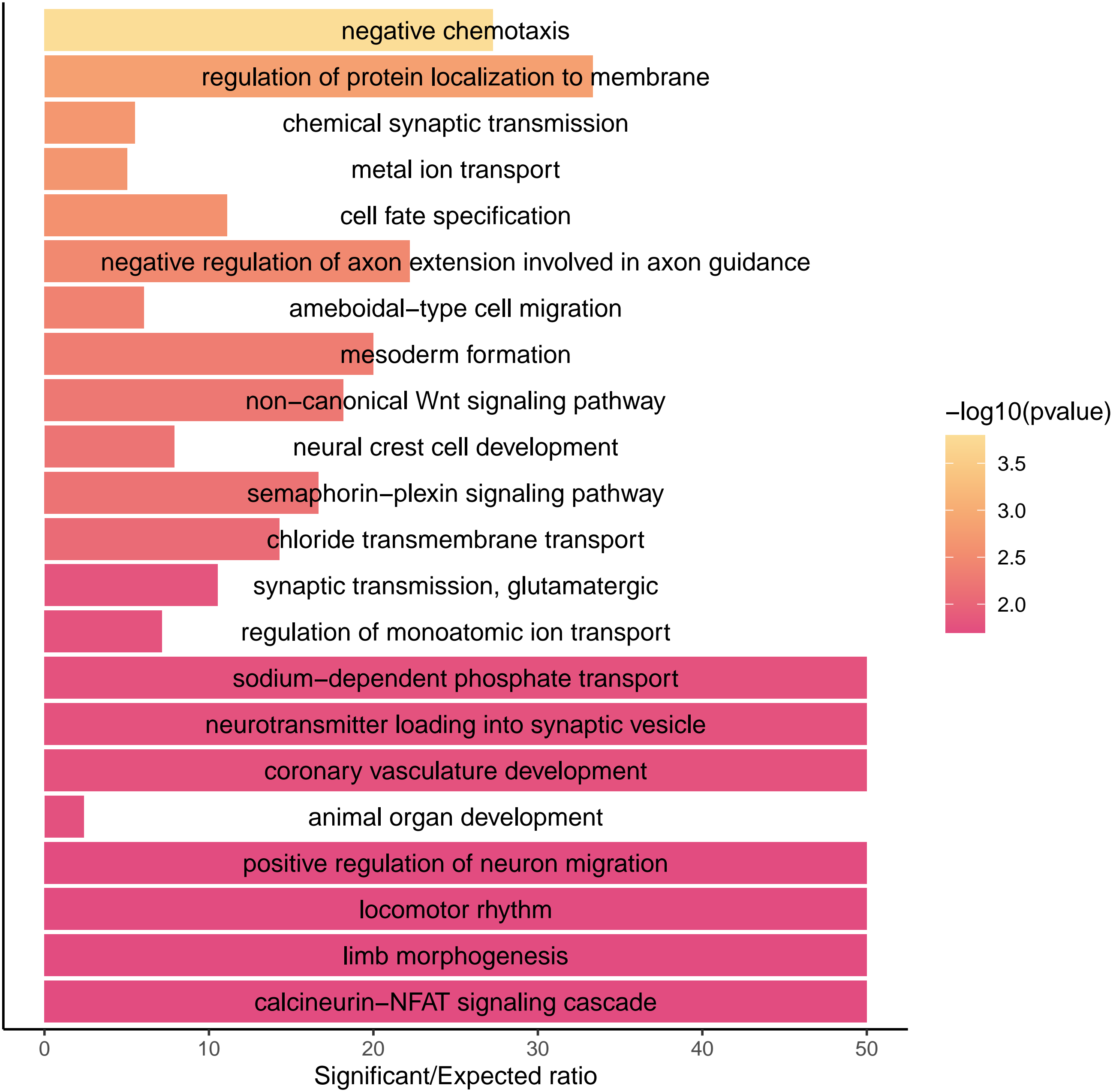

negative chemotaxis
regulation of protein localization to membrane
chemical synaptic transmission
metal ion transport
cell fate specification
negative regulation of axon extension involved in axon guidance
ameboidal−type cell migration
mesoderm formation
non−canonical Wnt signaling pathway
neural crest cell development
semaphorin−plexin signaling pathway
chloride transmembrane transport
synaptic transmission, glutamatergic
regulation of monoatomic ion transport
sodium−dependent phosphate transport
neurotransmitter loading into synaptic vesicle
coronary vasculature development
animal organ development
positive regulation of neuron migration
locomotor rhythm
limb morphogenesis
calcineurin−NFAT signaling cascade
0
10
20
30
40
50
Significant/Expected ratio
−log10(pvalue)
3.5
3.0
2.5
2.0

### 21_Oligo

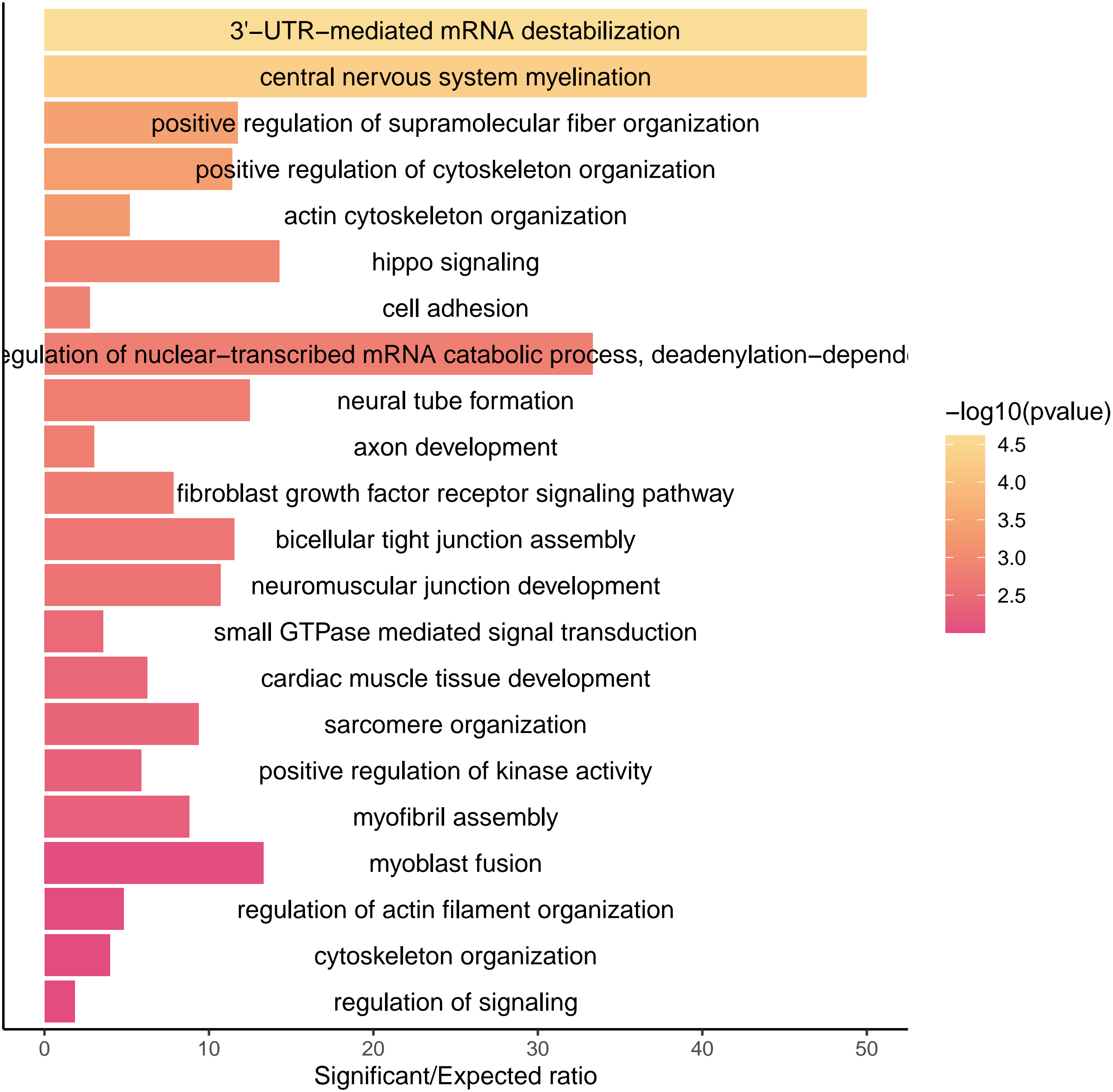

3'−UTR−mediated mRNA destabilization
central nervous system myelination
positive regulation of supramolecular fiber organization
positive regulation of cytoskeleton organization
actin cytoskeleton organization
hippo signaling
cell adhesion
egulation of nuclear−transcribed mRNA catabolic process, deadenylation−depend
neural tube formation
axon development
fibroblast growth factor receptor signaling pathway
bicellular tight junction assembly
neuromuscular junction development
small GTPase mediated signal transduction
cardiac muscle tissue development
sarcomere organization
positive regulation of kinase activity
myofibril assembly
myoblast fusion
regulation of actin filament organization
cytoskeleton organization
regulation of signaling
0 10 20 30 40 50
Significant/Expected ratio
−log10(pvalue)
4.5
4.0
3.5
3.0
2.5

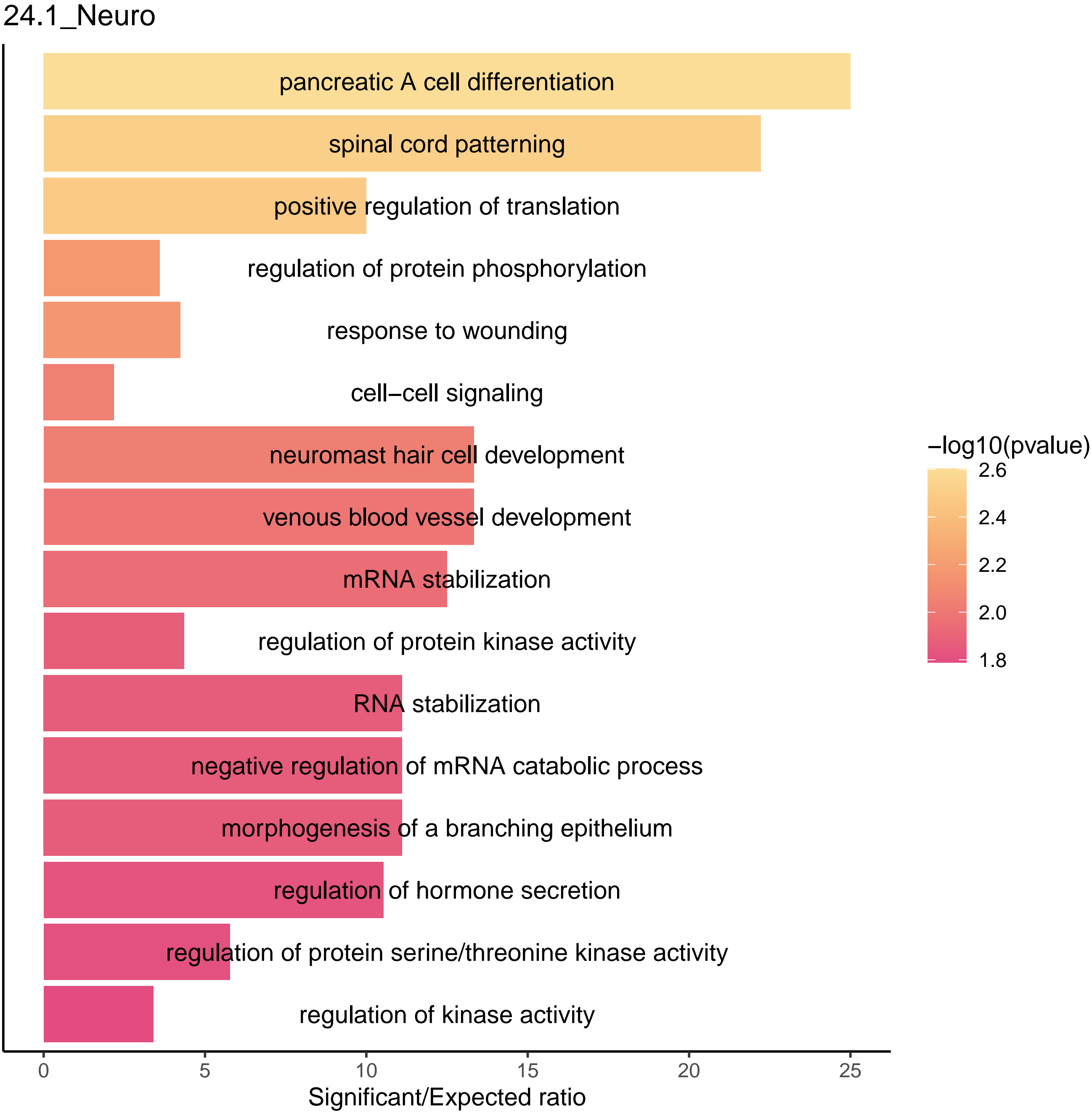

24.1_Neuro
pancreatic A cell differentiation
spinal cord patterning
positive regulation of translation
regulation of protein phosphorylation
response to wounding
cell−cell signaling
neuromast hair cell development
venous blood vessel development
mRNA stabilization
regulation of protein kinase activity
RNA stabilization
negative regulation of mRNA catabolic process
morphogenesis of a branching epithelium
regulation of hormone secretion
regulation of protein serine/threonine kinase activity
regulation of kinase activity
0
5
10
15
20
25
Significant/Expected ratio
−log10(pvalue)
2.6
2.4
2.2
2.0
1.8

### 26_OPC

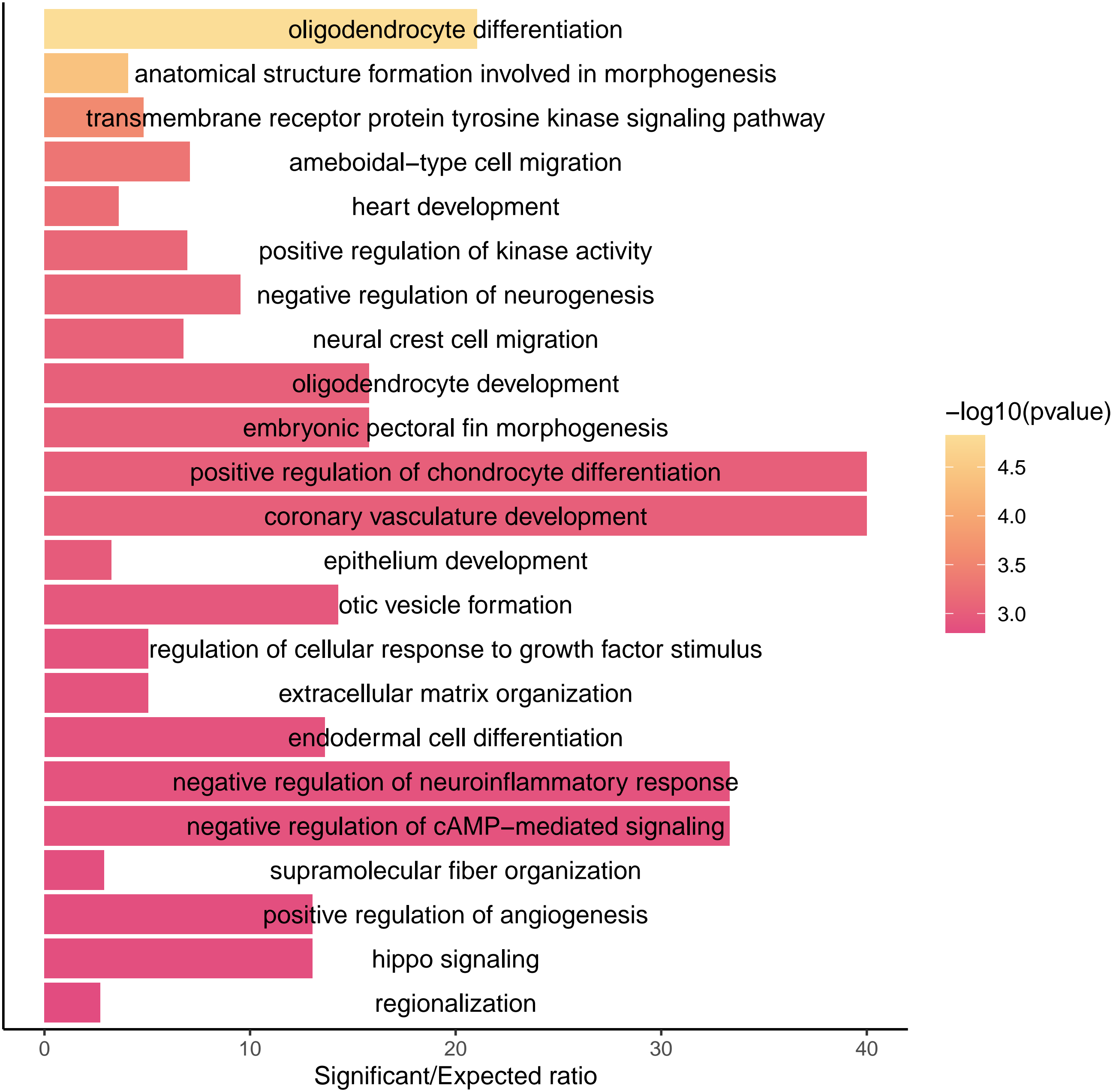

oligodendrocyte differentiation
anatomical structure formation involved in morphogenesis
transmembrane receptor protein tyrosine kinase signaling pathway
ameboidal−type cell migration
heart development
positive regulation of kinase activity
negative regulation of neurogenesis
neural crest cell migration
oligodendrocyte development
embryonic pectoral fin morphogenesis
positive regulation of chondrocyte differentiation
coronary vasculature development
epithelium development
otic vesicle formation
regulation of cellular response to growth factor stimulus
extracellular matrix organization
endodermal cell differentiation
negative regulation of neuroinflammatory response
negative regulation of cAMP−mediated signaling
supramolecular fiber organization
positive regulation of angiogenesis
hippo signaling
regionalization
0
10
20
30
40
Significant/Expected ratio
−log10(pvalue)
4.5
4.0
3.5
3.0

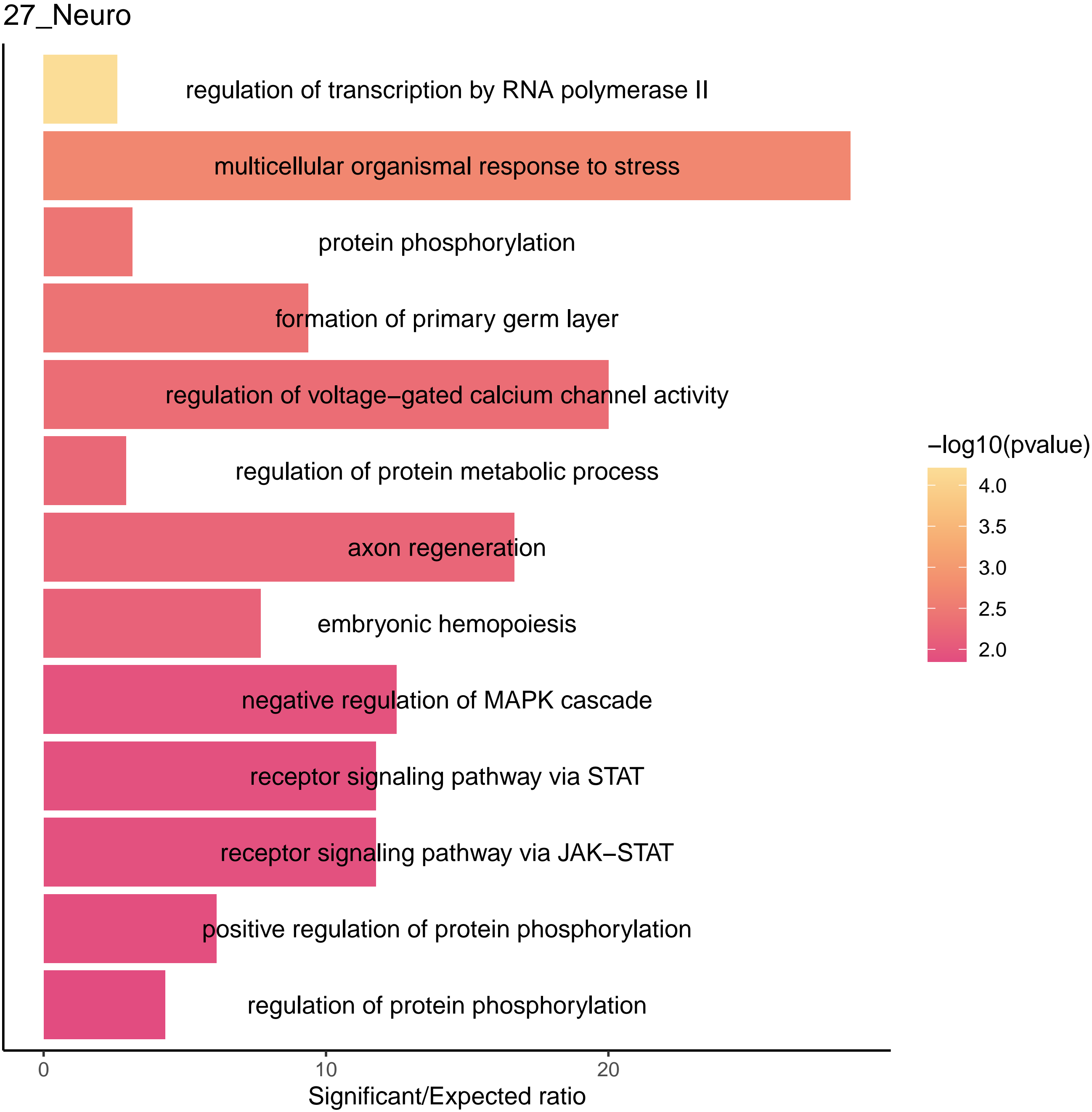

27_Neuro
regulation of transcription by RNA polymerase II
multicellular organismal response to stress
protein phosphorylation
formation of primary germ layer
regulation of voltage–gated calcium channel activity
regulation of protein metabolic process
axon regeneration
embryonic hemopoiesis
negative regulation of MAPK cascade
receptor signaling pathway via STAT
receptor signaling pathway via JAK–STAT
positive regulation of protein phosphorylation
regulation of protein phosphorylation
0
10
20
Significant/Expected ratio
–log10(pvalue)
4.0
3.5
3.0
2.5
2.0

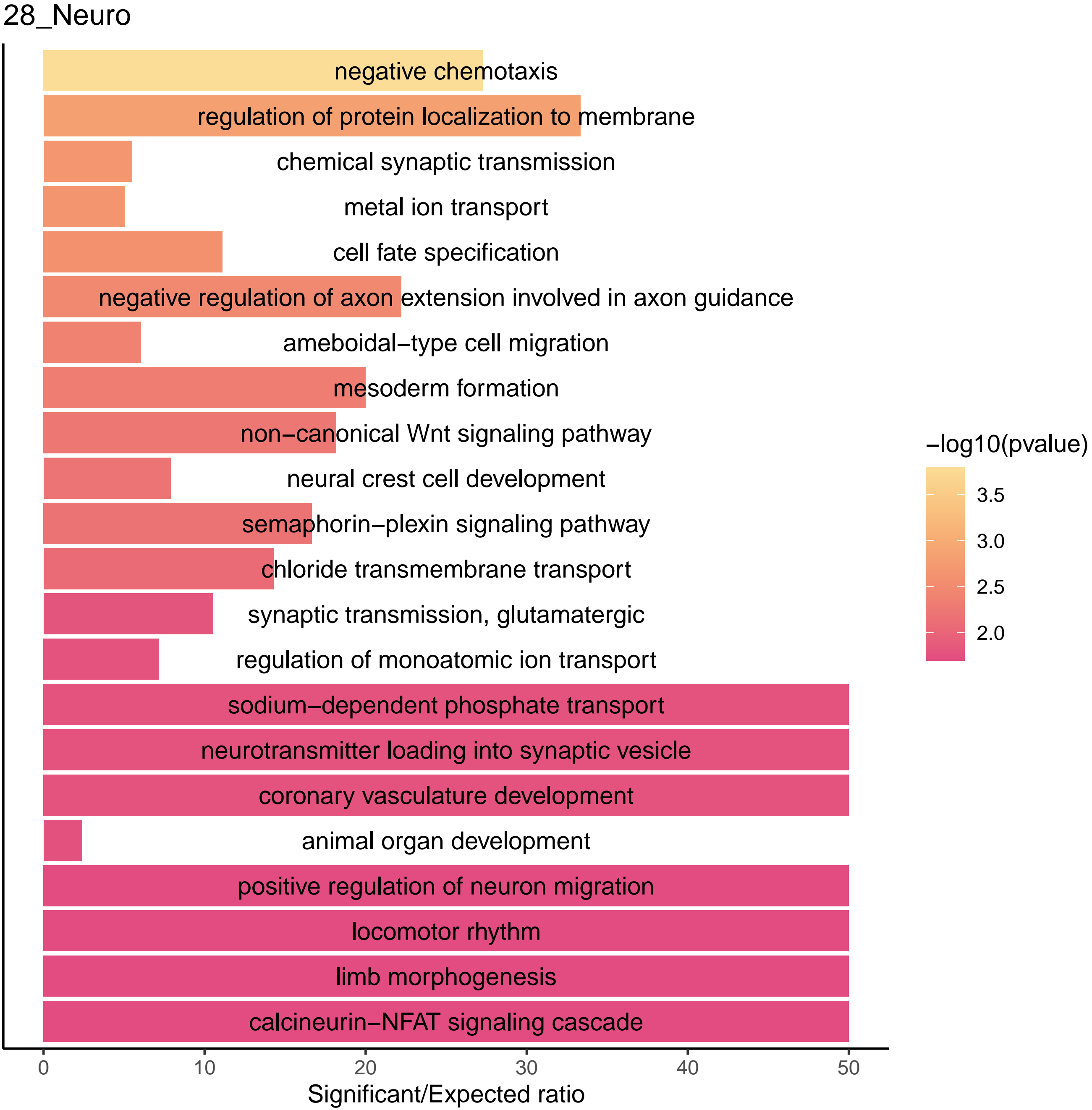

28_Neuro
negative chemotaxis
regulation of protein localization to membrane
chemical synaptic transmission
metal ion transport
cell fate specification
negative regulation of axon extension involved in axon guidance
ameboidal−type cell migration
mesoderm formation
non−canonical Wnt signaling pathway
neural crest cell development
semaphorin−plexin signaling pathway
chloride transmembrane transport
synaptic transmission, glutamatergic
regulation of monoatomic ion transport
sodium−dependent phosphate transport
neurotransmitter loading into synaptic vesicle
coronary vasculature development
animal organ development
positive regulation of neuron migration
locomotor rhythm
limb morphogenesis
calcineurin−NFAT signaling cascade
0
10
20
30
40
50
Significant/Expected ratio
−log10(pvalue)
3.5
3.0
2.5
2.0

### 32_Glial

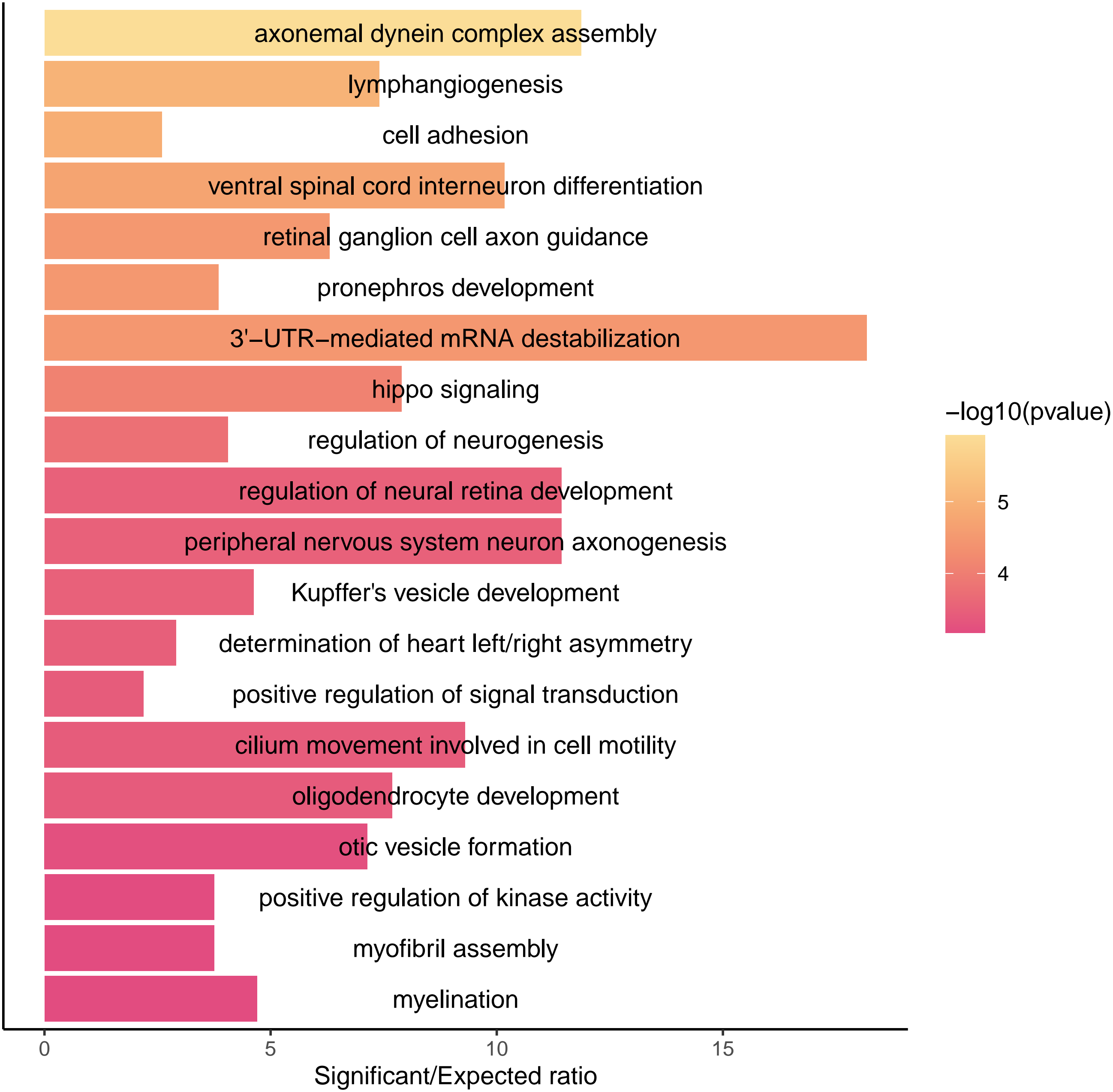

axonemal dynein complex assembly
lymphangiogenesis
cell adhesion
ventral spinal cord interneuron differentiation
retinal ganglion cell axon guidance
pronephros development
3'−UTR−mediated mRNA destabilization
hippo signaling
regulation of neurogenesis
regulation of neural retina development
peripheral nervous system neuron axonogenesis
Kupffer's vesicle development
determination of heart left/right asymmetry
positive regulation of signal transduction
cilium movement involved in cell motility
oligodendrocyte development
otic vesicle formation
positive regulation of kinase activity
myofibril assembly
myelination
0 5 10 15
Significant/Expected ratio
−log10(pvalue)
5
4

### 35.0_avp.crhb

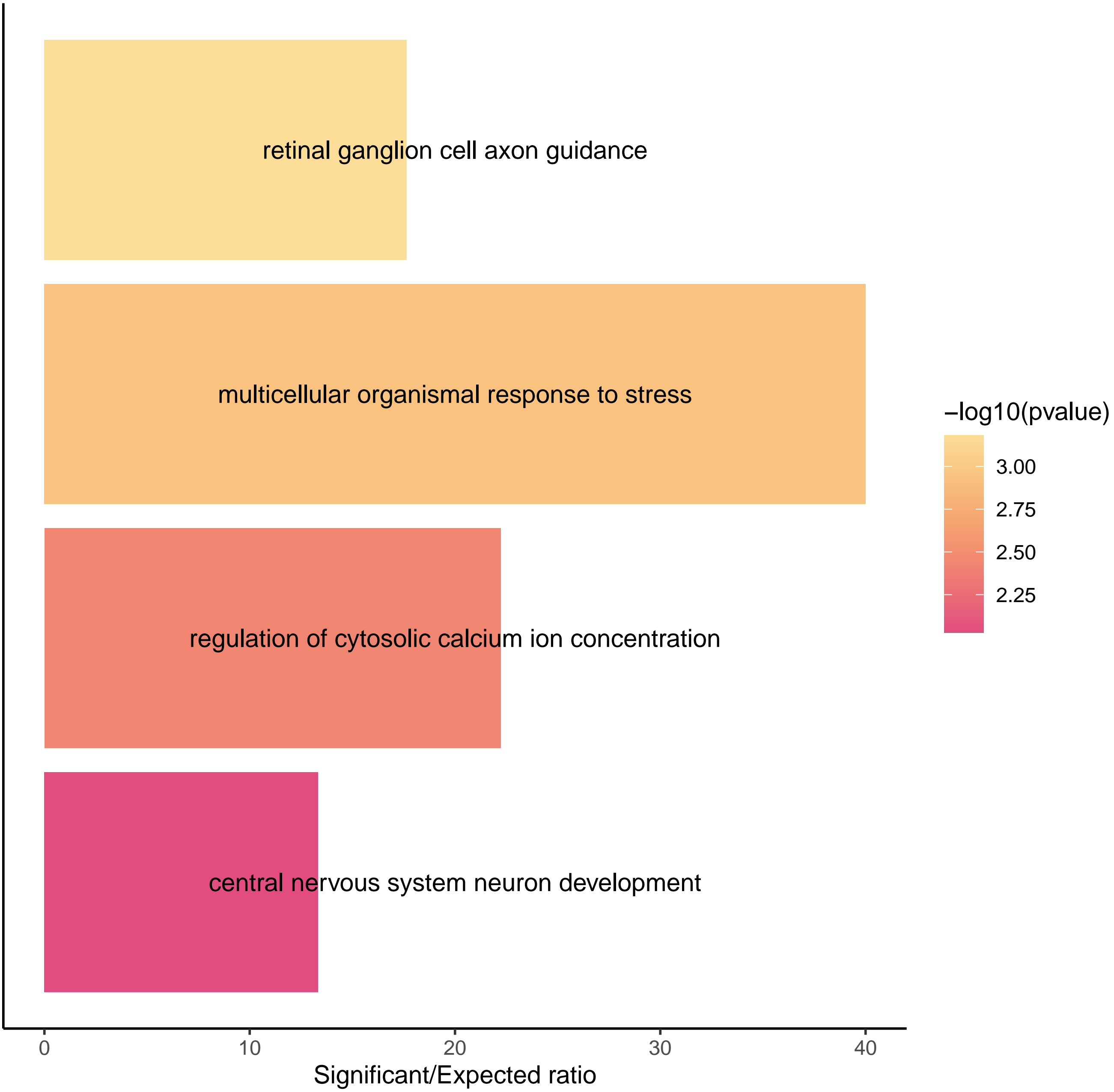

retinal ganglion cell axon guidance
multicellular organismal response to stress
regulation of cytosolic calcium ion concentration
central nervous system neuron development
0
10
20
30
40
Significant/Expected ratio
–log10(pvalue)
3.00
2.75
2.50
2.25

### 35.1_avp

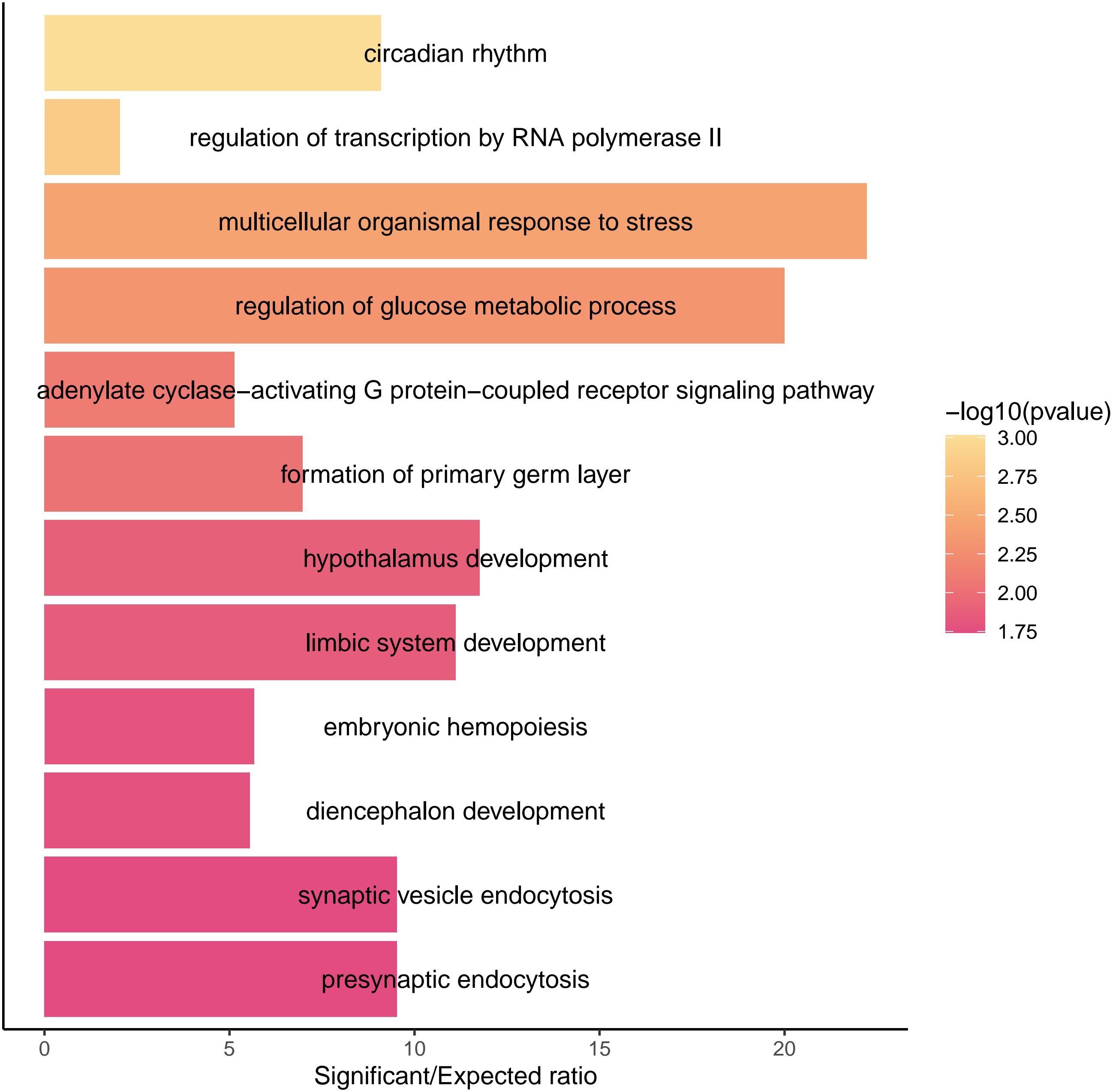

circadian rhythm
regulation of transcription by RNA polymerase II
multicellular organismal response to stress
regulation of glucose metabolic process
adenylate cyclase−activating G protein−coupled receptor signaling pathway
formation of primary germ layer
hypothalamus development
limbic system development
embryonic hemopoiesis
diencephalon development
synaptic vesicle endocytosis
presynaptic endocytosis
0
5
10
15
20
Significant/Expected ratio
−log10(pvalue)
3.00
2.75
2.50
2.25
2.00
1.75

3_kiss1

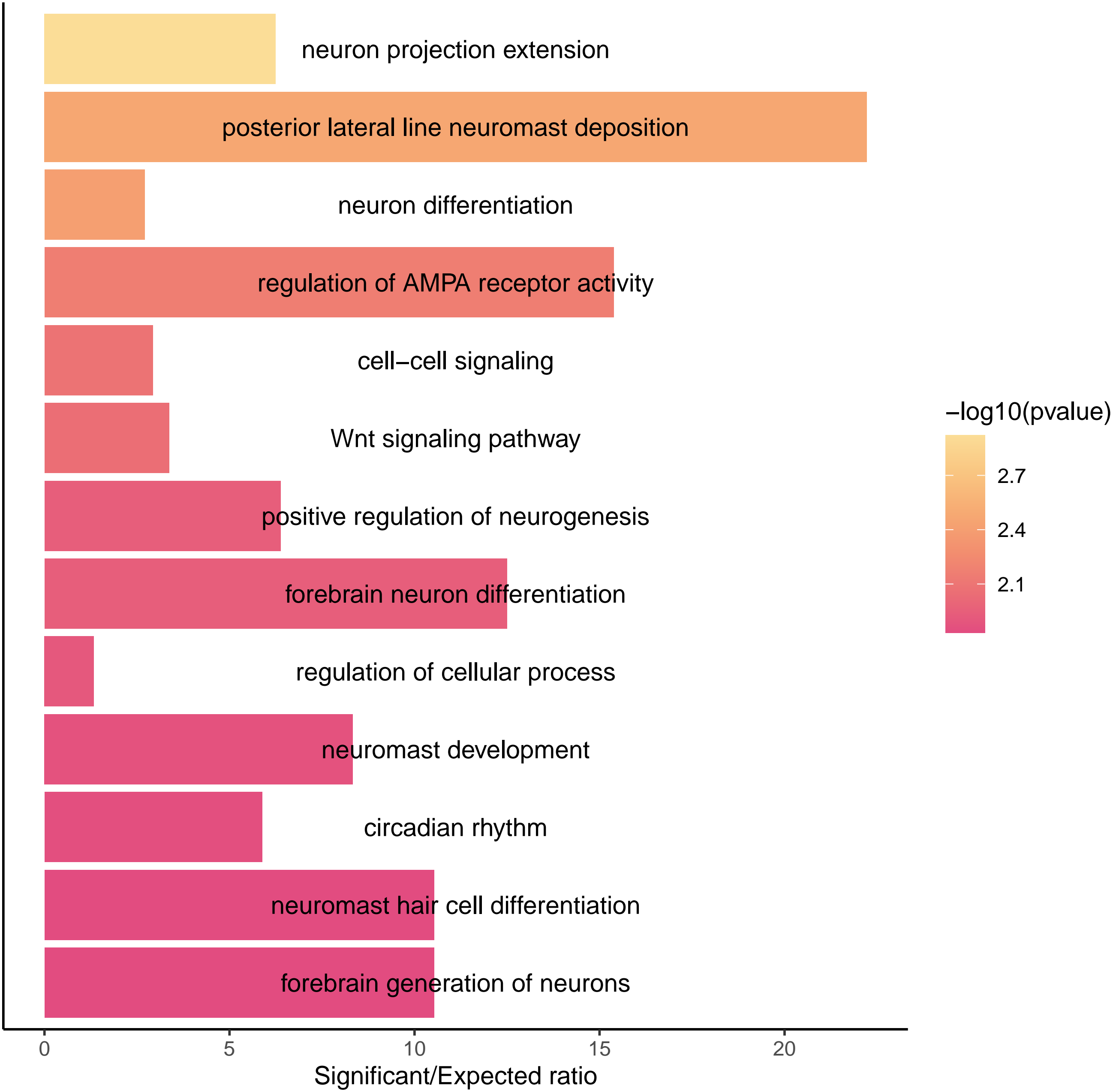

neuron projection extension
posterior lateral line neuromast deposition
neuron differentiation
regulation of AMPA receptor activity
cell−cell signaling
Wnt signaling pathway
positive regulation of neurogenesis
forebrain neuron differentiation
regulation of cellular process
neuromast development
circadian rhythm
neuromast hair cell differentiation
forebrain generation of neurons
0
5
10
15
20
Significant/Expected ratio
−log10(pvalue)
2.7
2.4
2.1

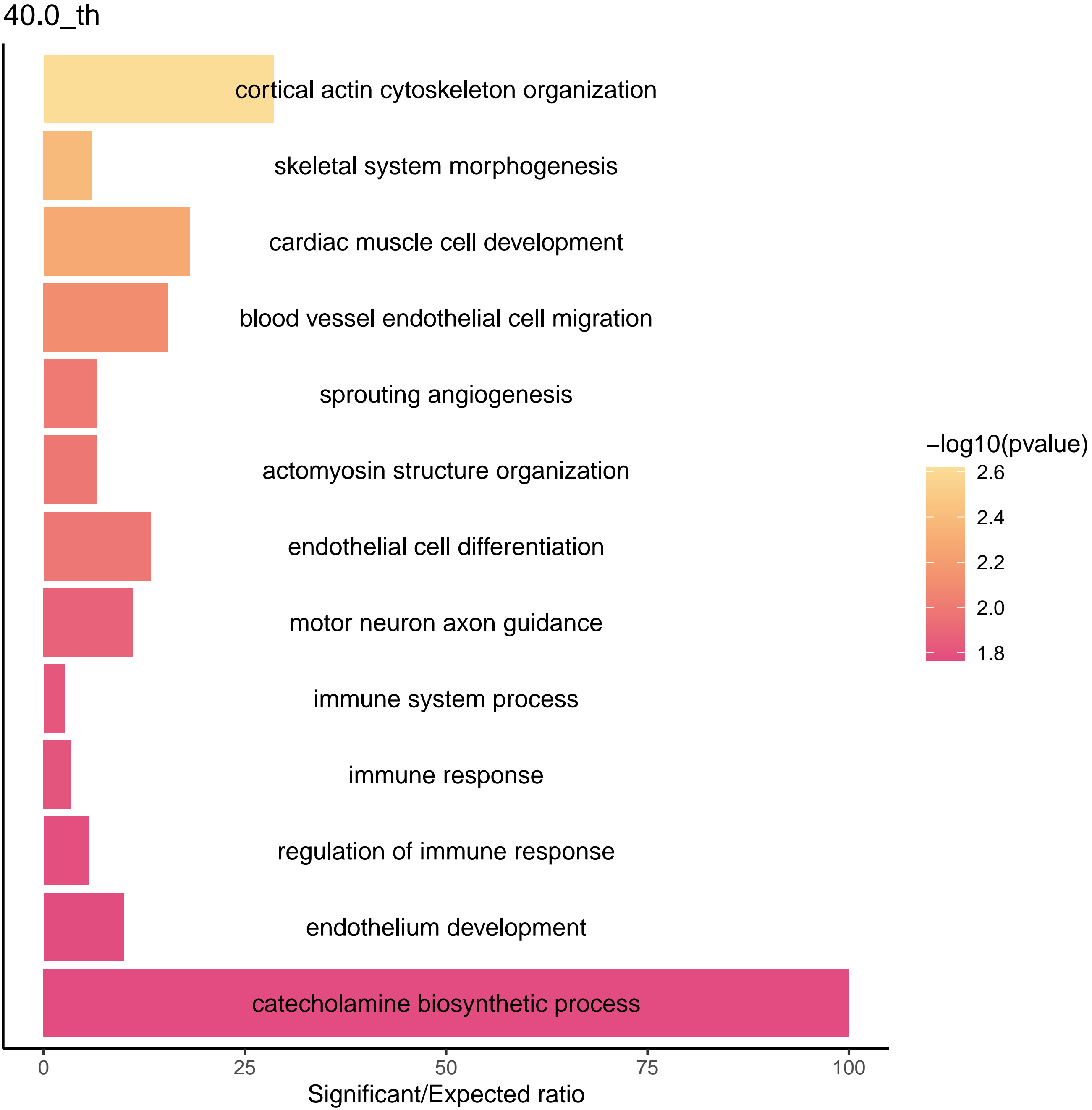

40.0_th
cortical actin cytoskeleton organization
skeletal system morphogenesis
cardiac muscle cell development
blood vessel endothelial cell migration
sprouting angiogenesis
actomyosin structure organization
endothelial cell differentiation
motor neuron axon guidance
immune system process
immune response
regulation of immune response
endothelium development
catecholamine biosynthetic process
0
25
50
75
100
Significant/Expected ratio
–log10(pvalue)
2.6
2.4
2.2
2.0
1.8

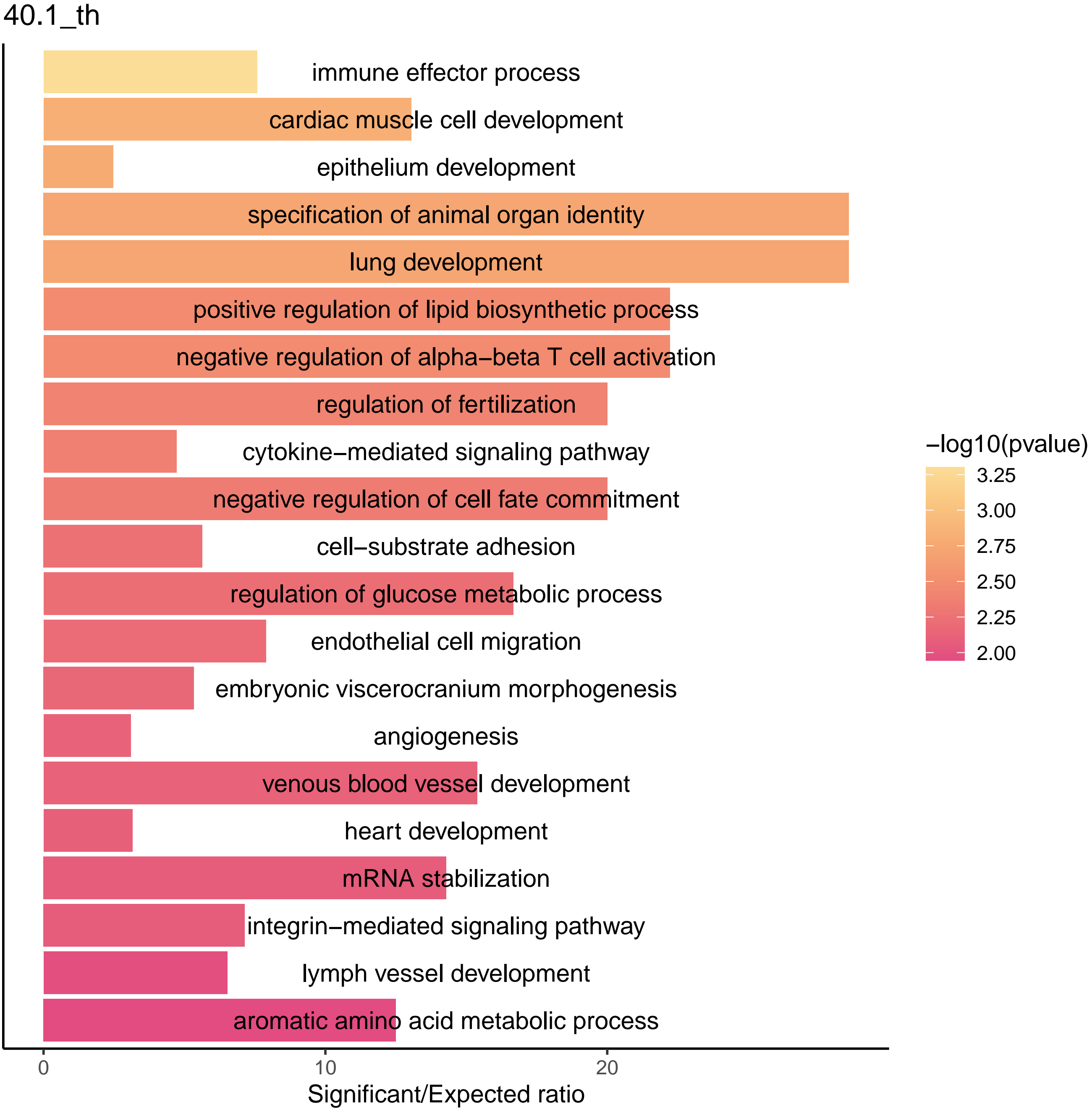

40.1_th
immune effector process
cardiac muscle cell development
epithelium development
specification of animal organ identity
lung development
positive regulation of lipid biosynthetic process
negative regulation of alpha−beta T cell activation
regulation of fertilization
cytokine−mediated signaling pathway
negative regulation of cell fate commitment
cell−substrate adhesion
regulation of glucose metabolic process
endothelial cell migration
embryonic viscerocranium morphogenesis
angiogenesis
venous blood vessel development
heart development
mRNA stabilization
integrin−mediated signaling pathway
lymph vessel development
aromatic amino acid metabolic process
0
10
20
Significant/Expected ratio
−log10(pvalue)
3.25
3.00
2.75
2.50
2.25
2.00

### 41_nppal

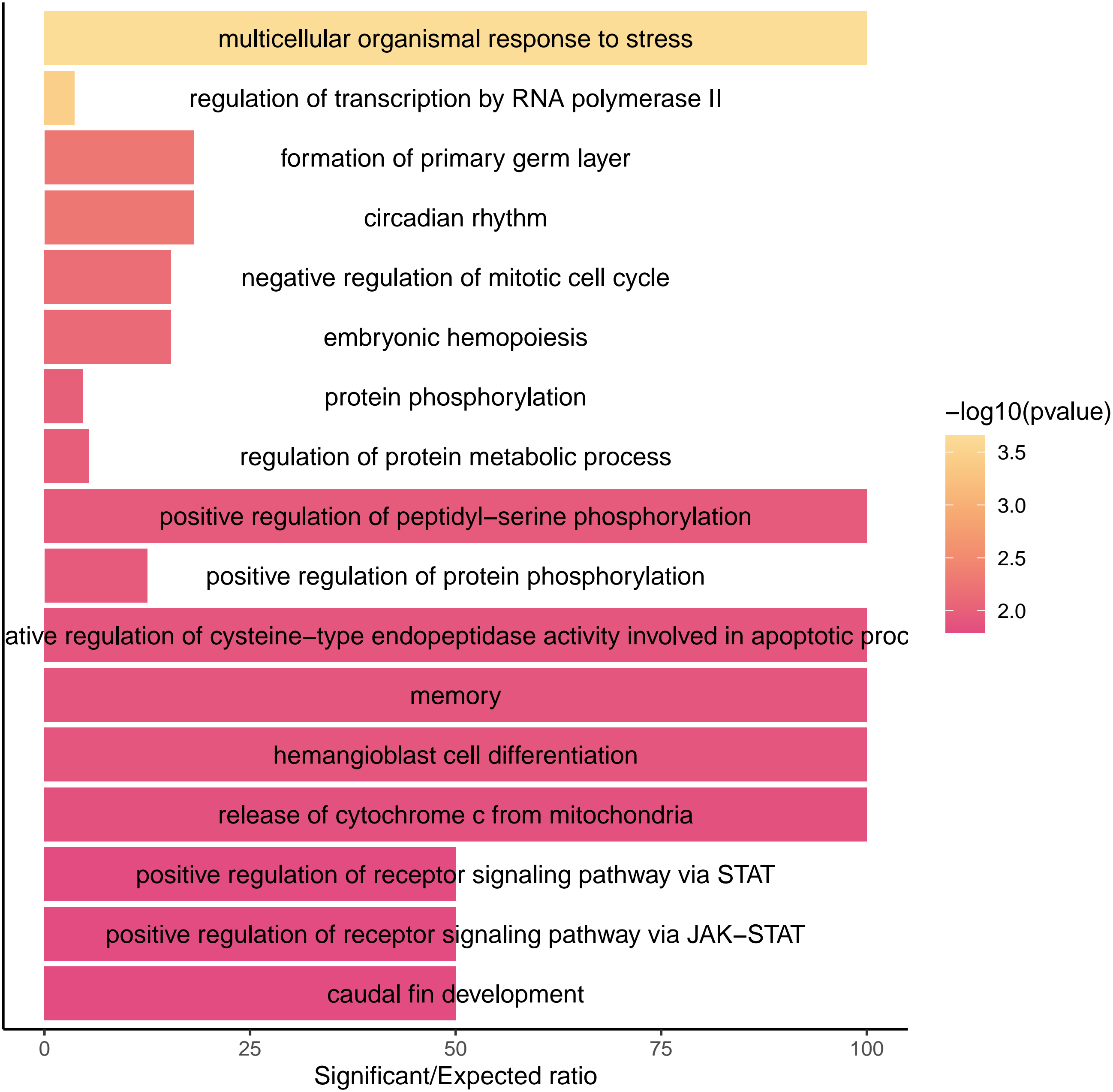

multicellular organismal response to stress
regulation of transcription by RNA polymerase II
formation of primary germ layer
circadian rhythm
negative regulation of mitotic cell cycle
embryonic hemopoiesis
protein phosphorylation
regulation of protein metabolic process
positive regulation of peptidyl−serine phosphorylation
positive regulation of protein phosphorylation
ative regulation of cysteine−type endopeptidase activity involved in apoptotic proc
memory
hemangioblast cell differentiation
release of cytochrome c from mitochondria
positive regulation of receptor signaling pathway via STAT
positive regulation of receptor signaling pathway via JAK−STAT
caudal fin development
0
25
50
75
100
Significant/Expected ratio
−log10(pvalue)
3.5
3.0
2.5
2.0

43_Micro

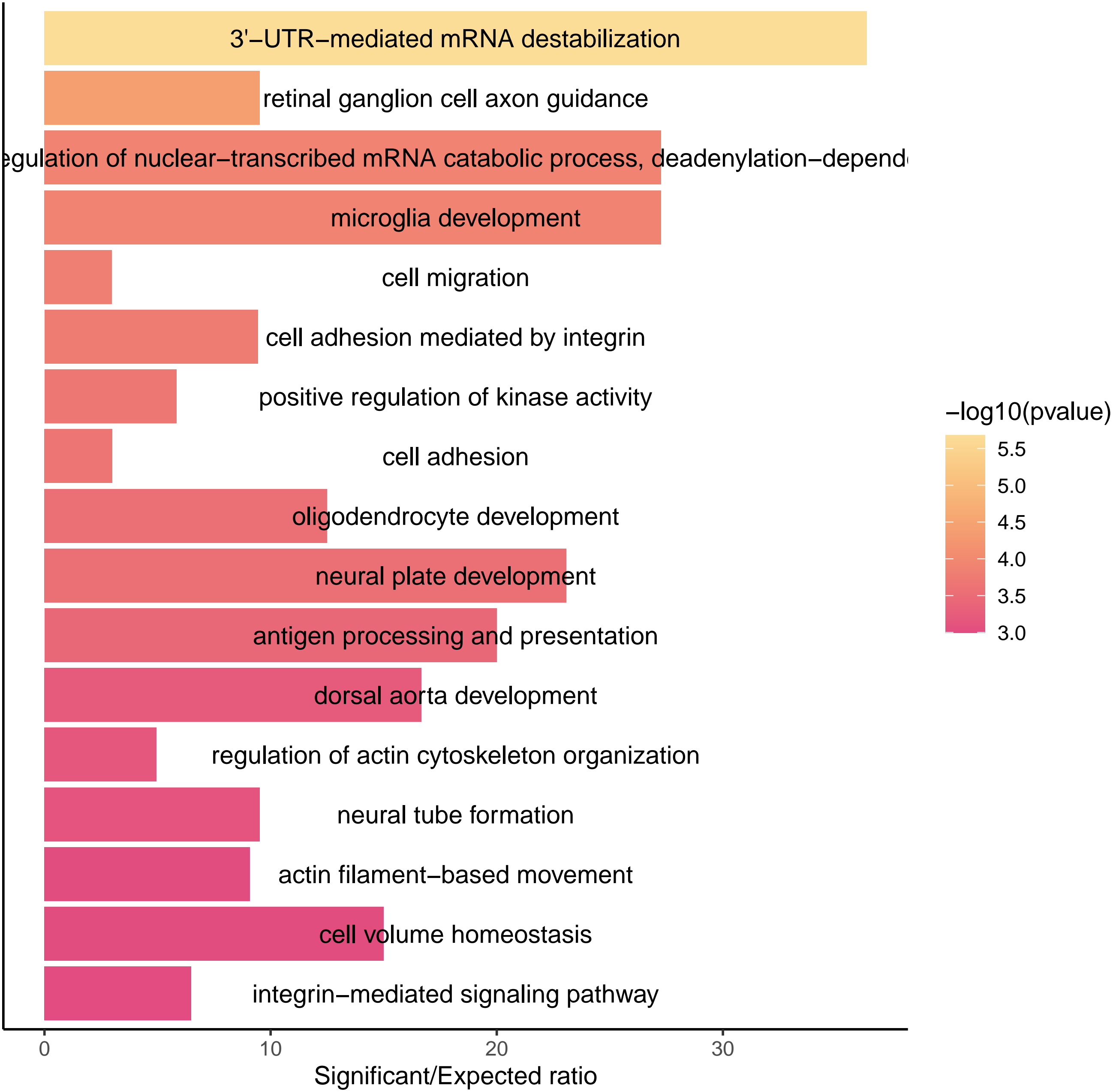

3'−UTR−mediated mRNA destabilization
retinal ganglion cell axon guidance
egulation of nuclear−transcribed mRNA catabolic process, deadenylation−depend
microglia development
cell migration
cell adhesion mediated by integrin
positive regulation of kinase activity
cell adhesion
oligodendrocyte development
neural plate development
antigen processing and presentation
dorsal aorta development
regulation of actin cytoskeleton organization
neural tube formation
actin filament−based movement
cell volume homeostasis
integrin−mediated signaling pathway
0
10
20
30
Significant/Expected ratio
−log10(pvalue)
5.5
5.0
4.5
4.0
3.5
3.0

### 45_sst1.1

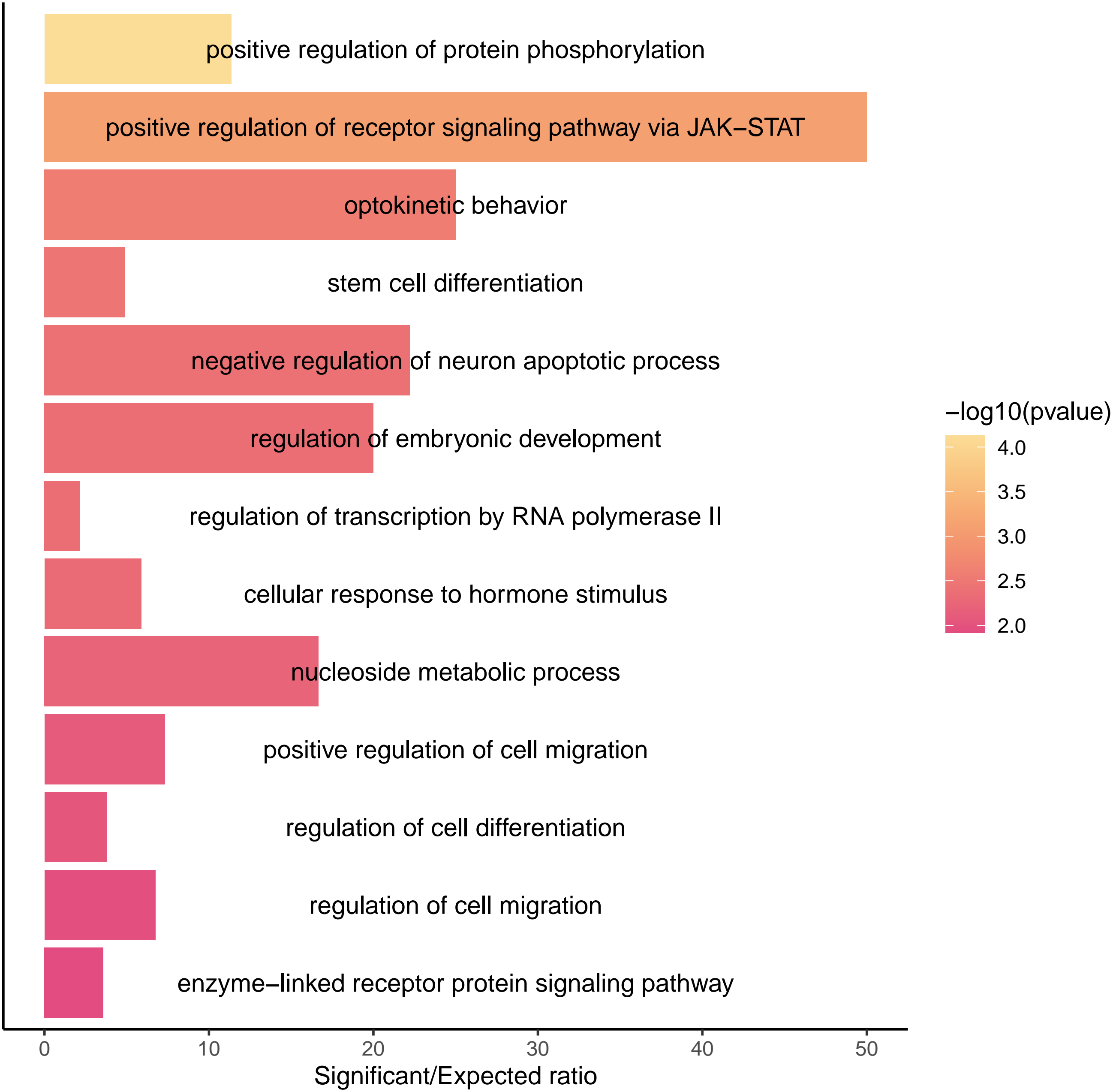

positive regulation of protein phosphorylation
positive regulation of receptor signaling pathway via JAK−STAT
optokinetic behavior
stem cell differentiation
negative regulation of neuron apoptotic process
regulation of embryonic development
regulation of transcription by RNA polymerase II
cellular response to hormone stimulus
nucleoside metabolic process
positive regulation of cell migration
regulation of cell differentiation
regulation of cell migration
enzyme−linked receptor protein signaling pathway
0
10
20
30
40
50
Significant/Expected ratio
−log10(pvalue)
4.0
3.5
3.0
2.5
2.0

### 46_Neuro

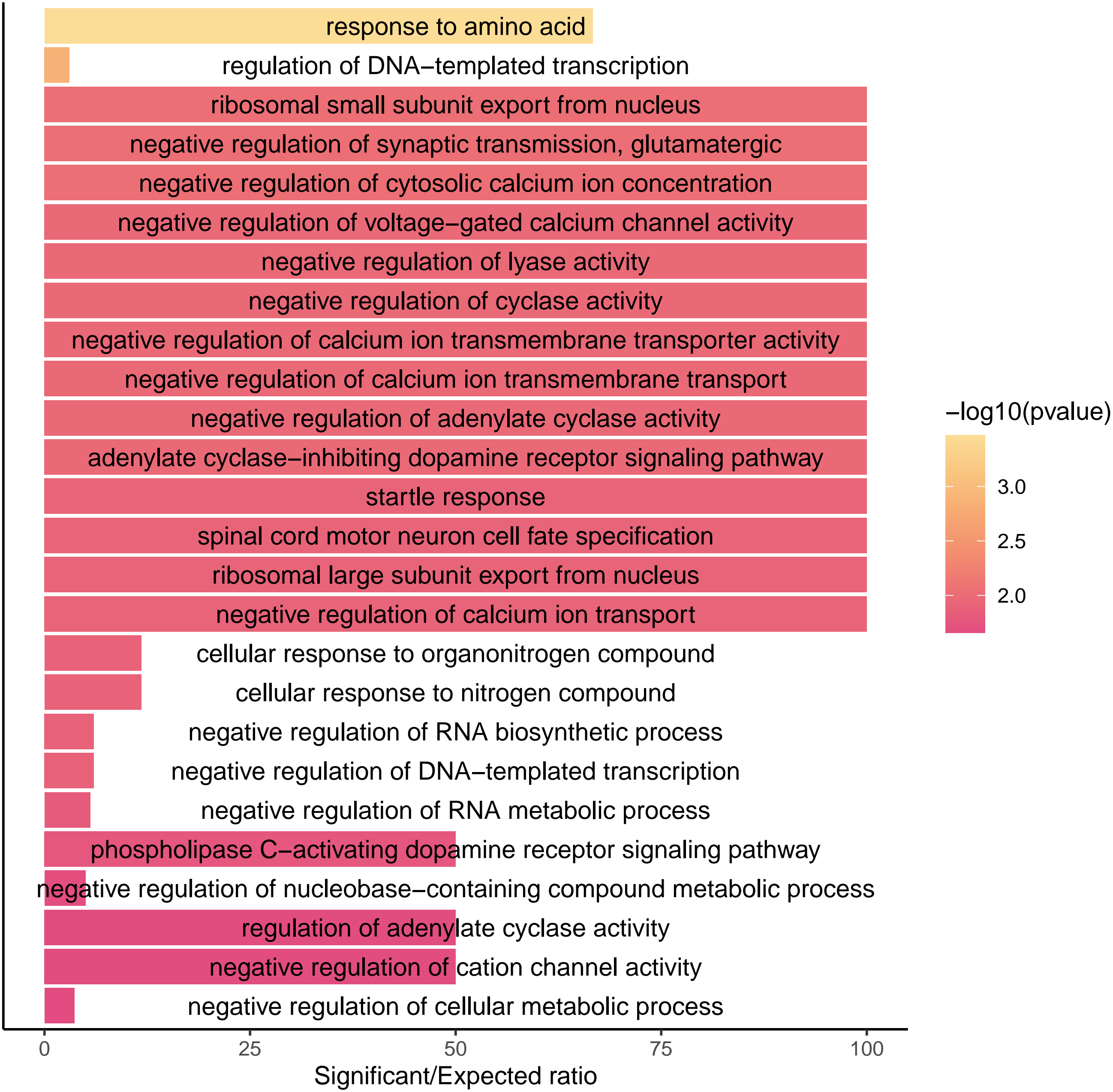

response to amino acid
regulation of DNA−templated transcription
ribosomal small subunit export from nucleus
negative regulation of synaptic transmission, glutamatergic
negative regulation of cytosolic calcium ion concentration
negative regulation of voltage−gated calcium channel activity
negative regulation of lyase activity
negative regulation of cyclase activity
negative regulation of calcium ion transmembrane transporter activity
negative regulation of calcium ion transmembrane transport
negative regulation of adenylate cyclase activity
adenylate cyclase−inhibiting dopamine receptor signaling pathway
startle response
spinal cord motor neuron cell fate specification
ribosomal large subunit export from nucleus
negative regulation of calcium ion transport
cellular response to organonitrogen compound
cellular response to nitrogen compound
negative regulation of RNA biosynthetic process
negative regulation of DNA−templated transcription
negative regulation of RNA metabolic process
phospholipase C−activating dopamine receptor signaling pathway
negative regulation of nucleobase−containing compound metabolic process
regulation of adenylate cyclase activity
negative regulation of cation channel activity
negative regulation of cellular metabolic process
0
25
50
75
100
Significant/Expected ratio
−log10(pvalue)
3.0
2.5
2.0

### 47_Epend

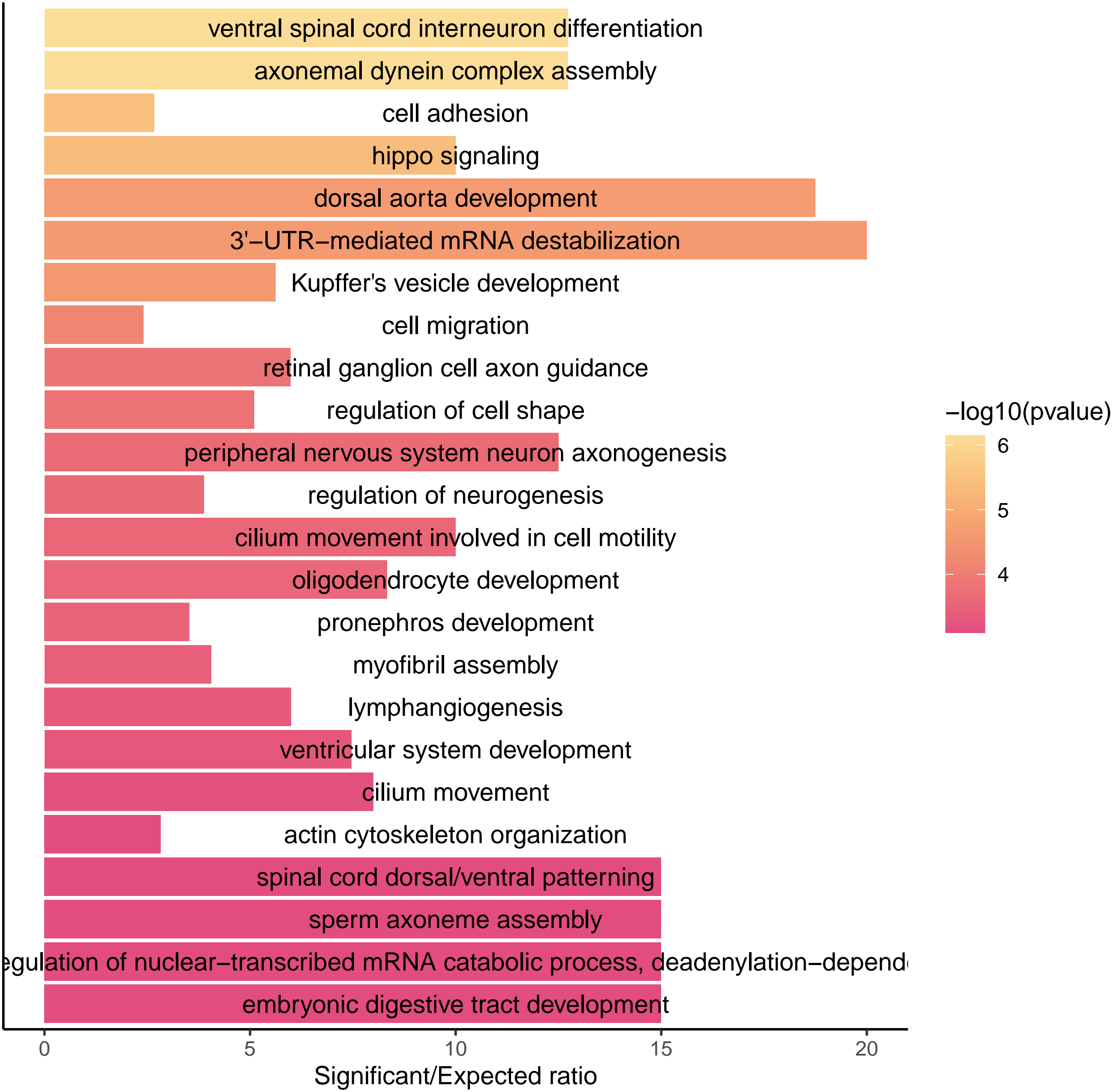

ventral spinal cord interneuron differentiation
axonemal dynein complex assembly
cell adhesion
hippo signaling
dorsal aorta development
3'–UTR–mediated mRNA destabilization
Kupffer's vesicle development
cell migration
retinal ganglion cell axon guidance
regulation of cell shape
peripheral nervous system neuron axonogenesis
regulation of neurogenesis
cilium movement involved in cell motility
oligodendrocyte development
pronephros development
myofibril assembly
lymphangiogenesis
ventricular system development
cilium movement
actin cytoskeleton organization
spinal cord dorsal/ventral patterning
sperm axoneme assembly
egulation of nuclear–transcribed mRNA catabolic process, deadenylation–depend
embryonic digestive tract development
0
5
10
15
20
Significant/Expected ratio
–log10(pvalue)
6
5
4

### 49_npy.sst1.1

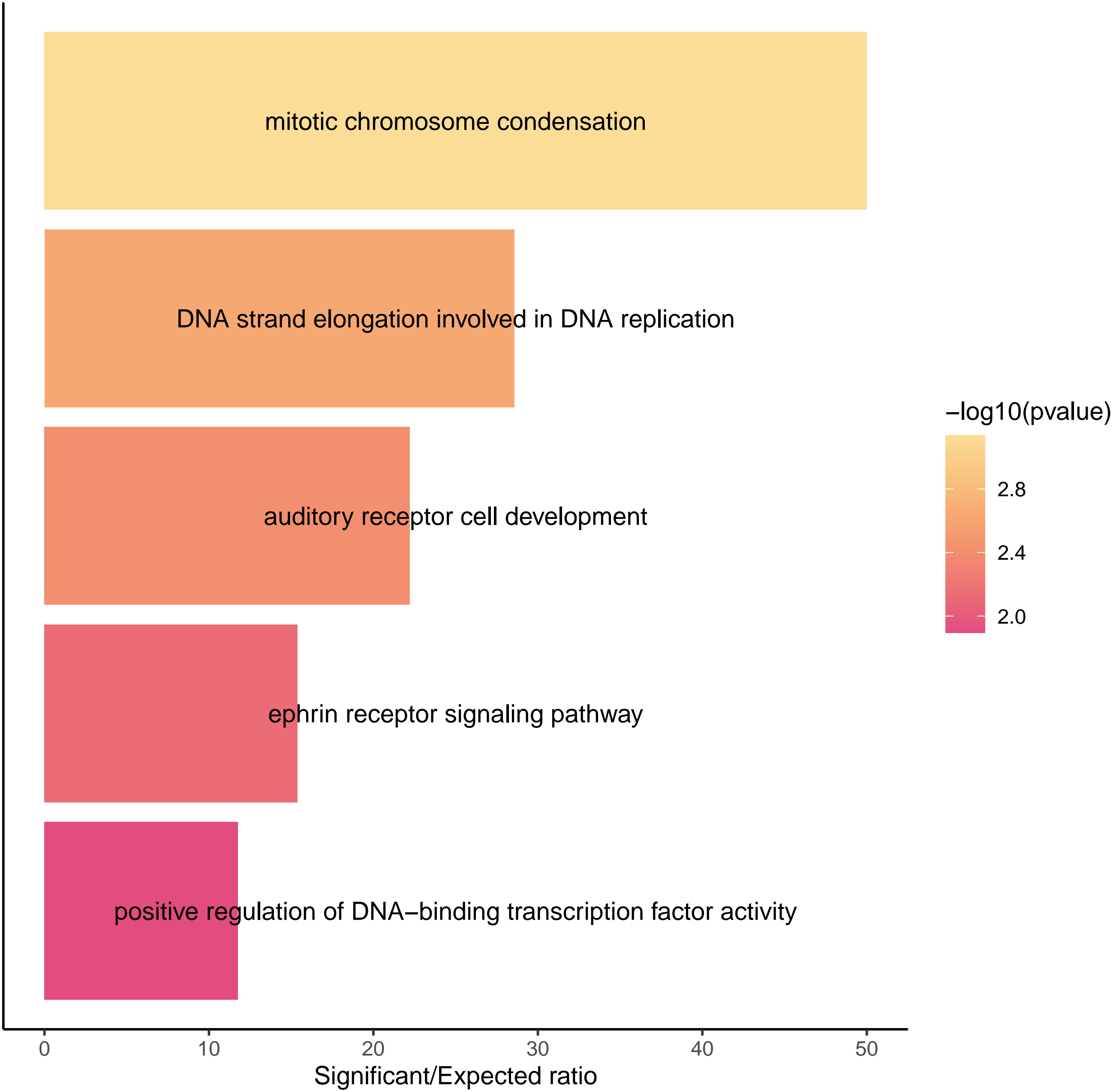

mitotic chromosome condensation
DNA strand elongation involved in DNA replication
auditory receptor cell development
ephrin receptor signaling pathway
positive regulation of DNA–binding transcription factor activity
0
10
20
30
40
50
Significant/Expected ratio
–log10(pvalue)
2.8
2.4
2.0

### 4_Neuro

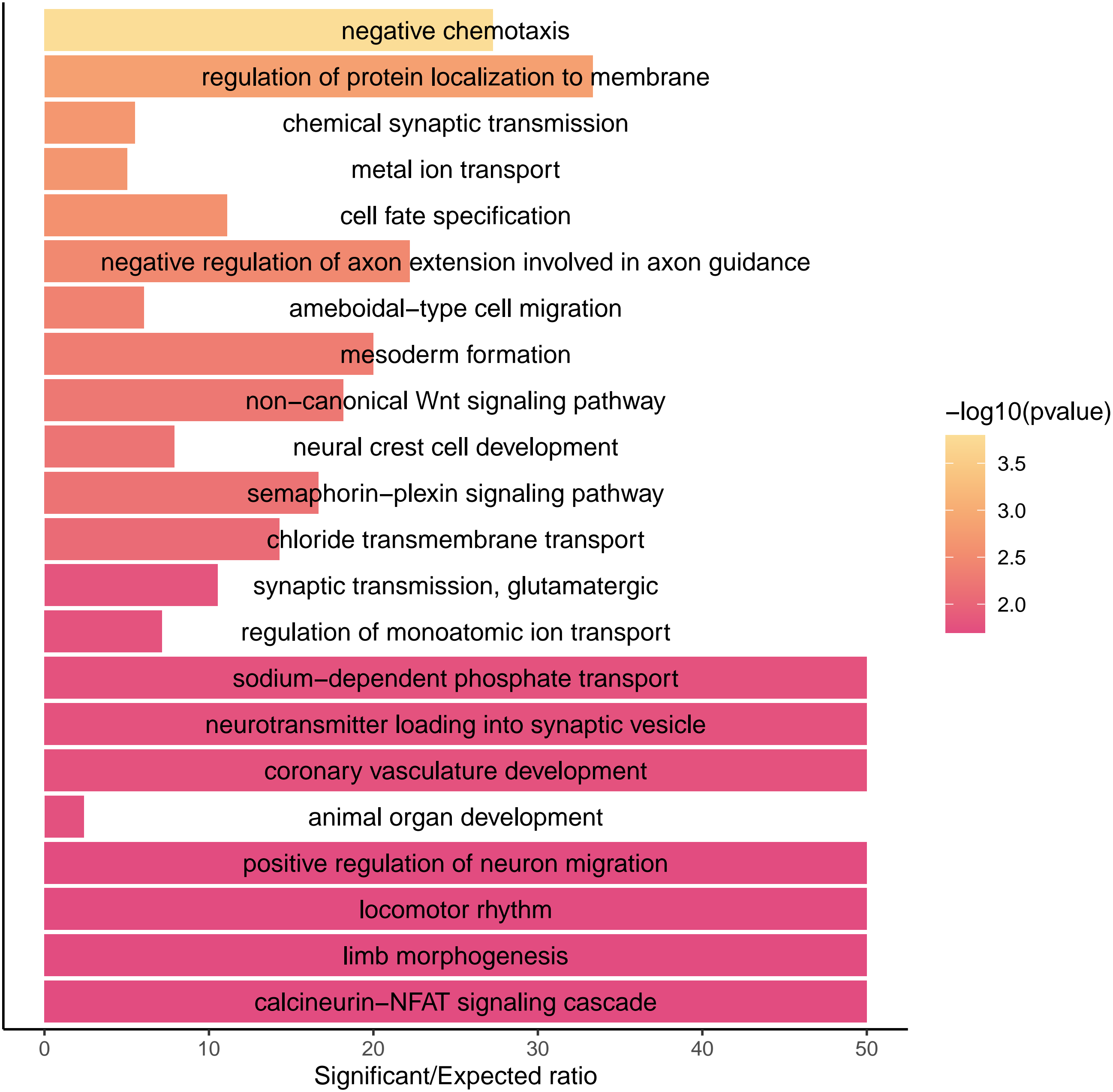

negative chemotaxis
regulation of protein localization to membrane
chemical synaptic transmission
metal ion transport
cell fate specification
negative regulation of axon extension involved in axon guidance
ameboidal−type cell migration
mesoderm formation
non−canonical Wnt signaling pathway
neural crest cell development
semaphorin−plexin signaling pathway
chloride transmembrane transport
synaptic transmission, glutamatergic
regulation of monoatomic ion transport
sodium−dependent phosphate transport
neurotransmitter loading into synaptic vesicle
coronary vasculature development
animal organ development
positive regulation of neuron migration
locomotor rhythm
limb morphogenesis
calcineurin−NFAT signaling cascade
0
10
20
30
40
50
Significant/Expected ratio
−log10(pvalue)
3.5
3.0
2.5
2.0

### 5_Neuro

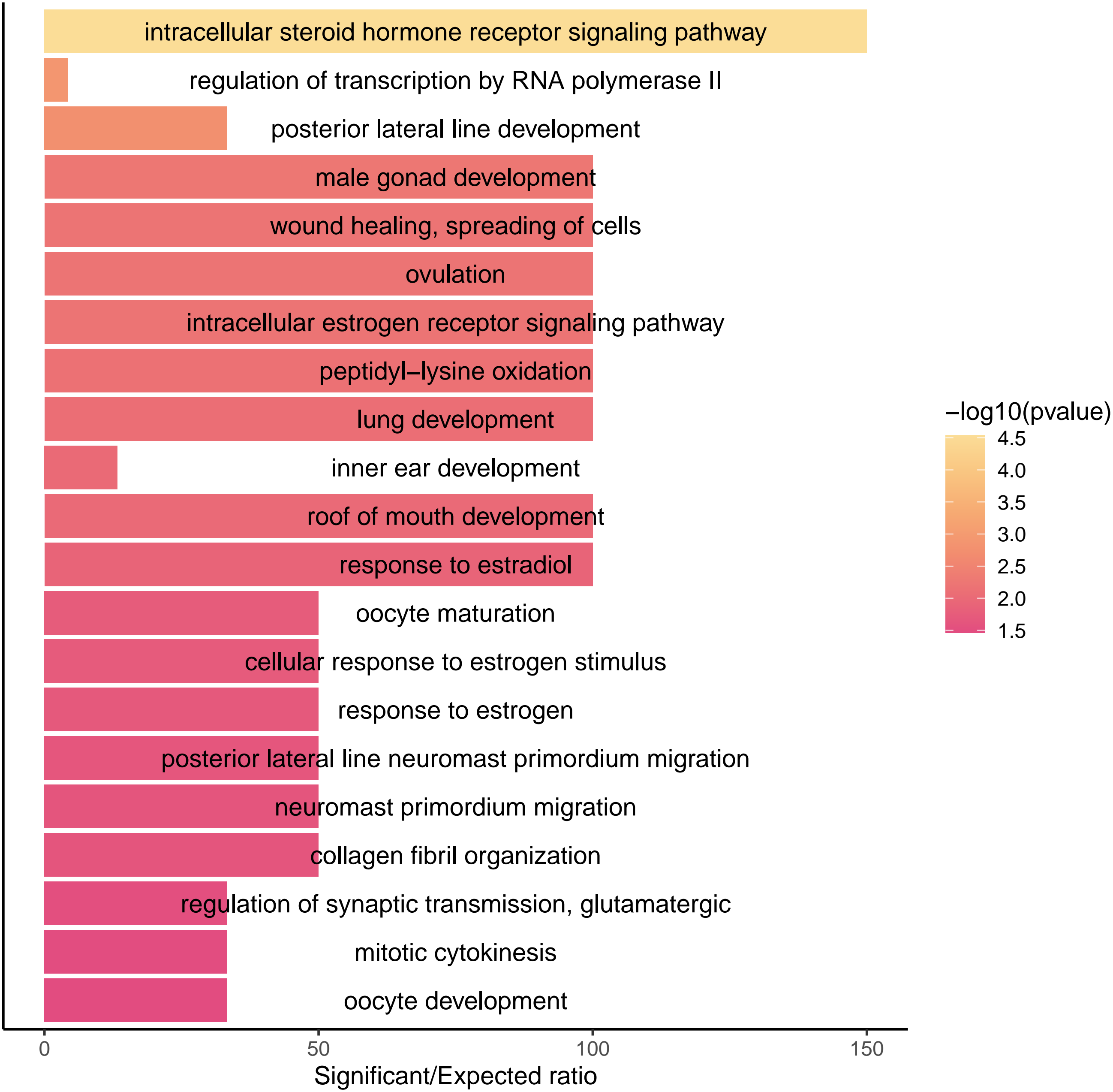

intracellular steroid hormone receptor signaling pathway
regulation of transcription by RNA polymerase II
posterior lateral line development
male gonad development
wound healing, spreading of cells
ovulation
intracellular estrogen receptor signaling pathway
peptidyl–lysine oxidation
lung development
inner ear development
roof of mouth development
response to estradiol
oocyte maturation
cellular response to estrogen stimulus
response to estrogen
posterior lateral line neuromast primordium migration
neuromast primordium migration
collagen fibril organization
regulation of synaptic transmission, glutamatergic
mitotic cytokinesis
oocyte development
0
50
100
150
Significant/Expected ratio
–log10(pvalue)
4.5
4.0
3.5
3.0
2.5
2.0
1.5

6.0_galn.crhb

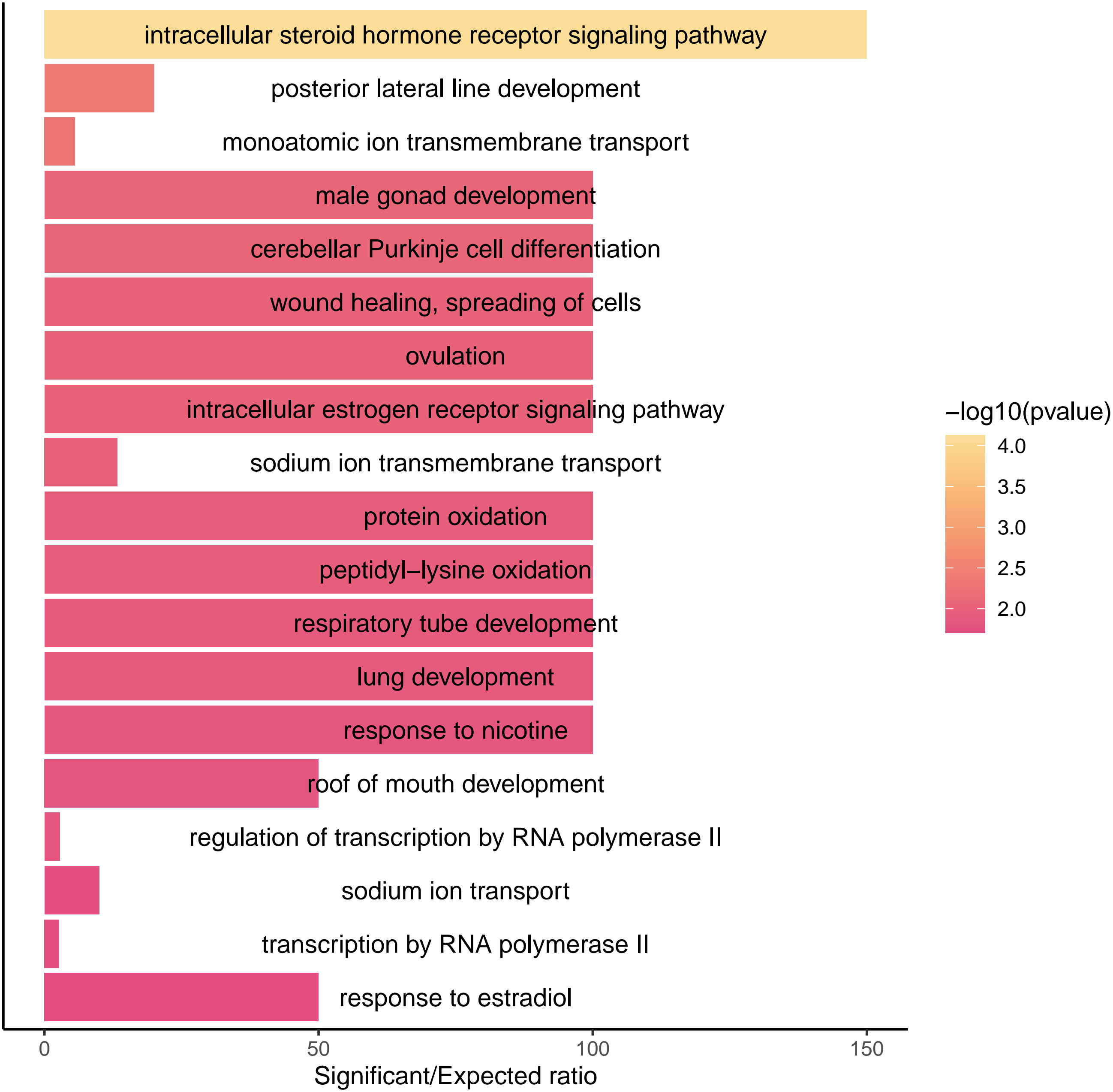

intracellular steroid hormone receptor signaling pathway
posterior lateral line development
monoatomic ion transmembrane transport
male gonad development
cerebellar Purkinje cell differentiation
wound healing, spreading of cells
ovulation
intracellular estrogen receptor signaling pathway
sodium ion transmembrane transport
protein oxidation
peptidyl–lysine oxidation
respiratory tube development
lung development
response to nicotine
roof of mouth development
regulation of transcription by RNA polymerase II
sodium ion transport
transcription by RNA polymerase II
response to estradiol
0
50
100
150
Significant/Expected ratio
–log10(pvalue)
4.0
3.5
3.0
2.5
2.0

### 6.1_Neuro

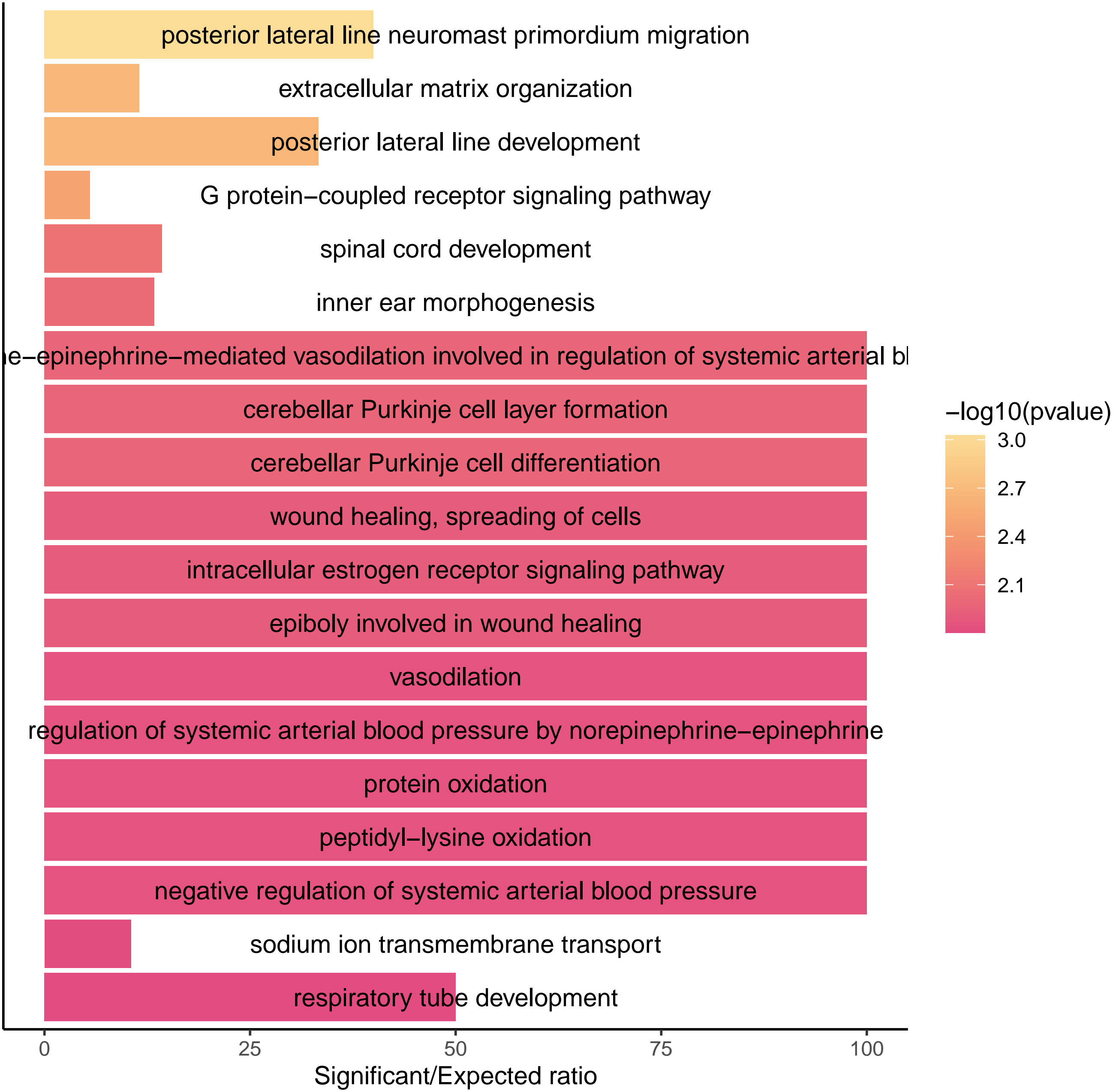

posterior lateral line neuromast primordium migration
extracellular matrix organization
posterior lateral line development
G protein−coupled receptor signaling pathway
spinal cord development
inner ear morphogenesis
[illegible]e−epinephrine−mediated vasodilation involved in regulation of systemic arterial bl[illegible]
cerebellar Purkinje cell layer formation
cerebellar Purkinje cell differentiation
wound healing, spreading of cells
intracellular estrogen receptor signaling pathway
epiboly involved in wound healing
vasodilation
regulation of systemic arterial blood pressure by norepinephrine−epinephrine
protein oxidation
peptidyl−lysine oxidation
negative regulation of systemic arterial blood pressure
sodium ion transmembrane transport
respiratory tube development
0
25
50
75
100
Significant/Expected ratio
−log10(pvalue)
3.0
2.7
2.4
2.1

### 9_kiss1

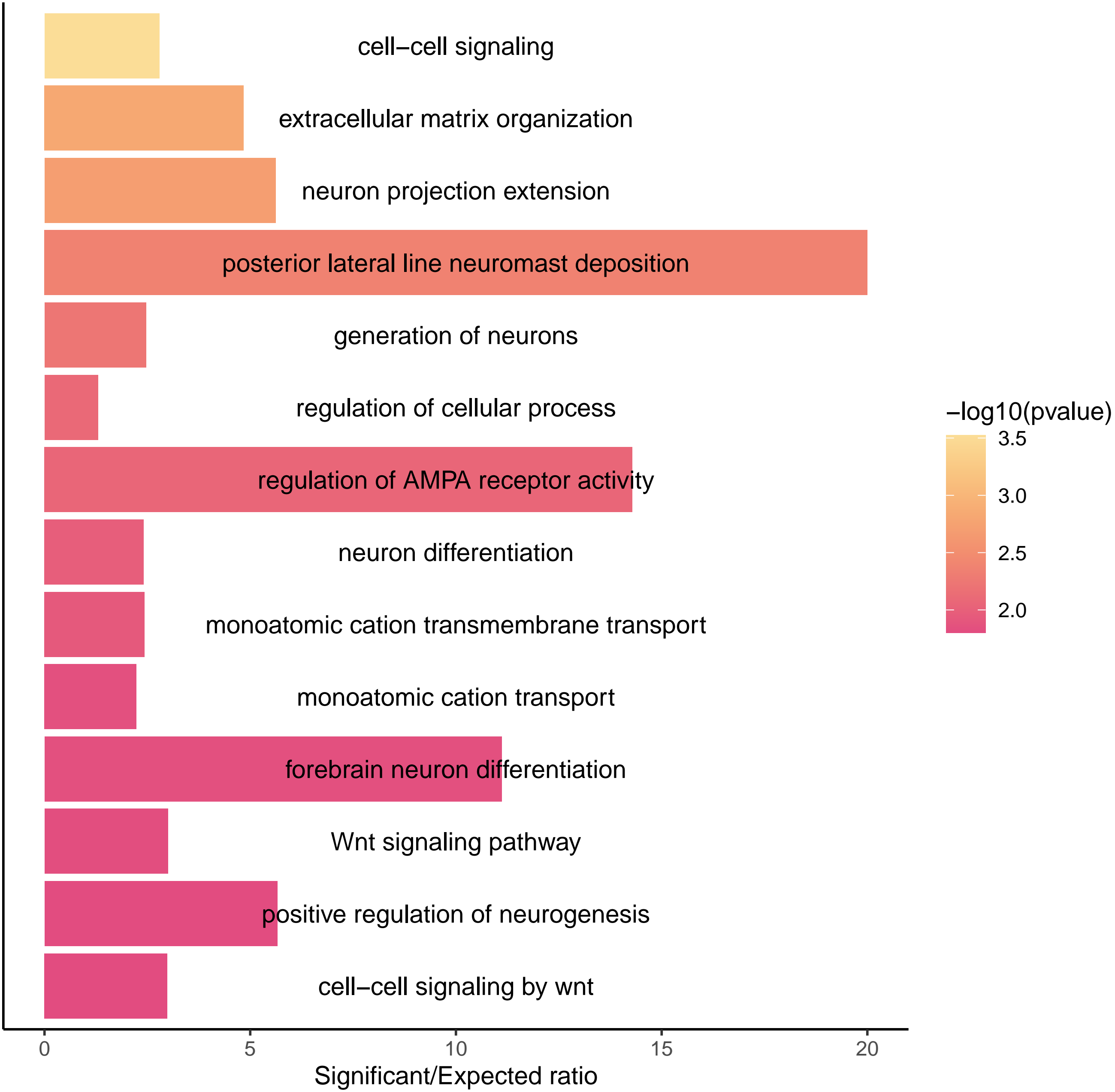

cell–cell signaling
extracellular matrix organization
neuron projection extension
posterior lateral line neuromast deposition
generation of neurons
regulation of cellular process
regulation of AMPA receptor activity
neuron differentiation
monoatomic cation transmembrane transport
monoatomic cation transport
forebrain neuron differentiation
Wnt signaling pathway
positive regulation of neurogenesis
cell–cell signaling by wnt
0
5
10
15
20
Significant/Expected ratio
–log10(pvalue)
3.5
3.0
2.5
2.0
