## Supplementary material for "Developmental glucocorticoid excess latently sensitises preoptic neuroendocrine subpopulations to acute stress in adulthood": Supplementary_Data_5_coverage_plots_DEG_loci_SST-MR.pdf

Coverage plots of chromatin accessibility at DEG loci in SST-MR

Choi et al. Developmental glucocorticoid excess latently sensitises preoptic neuroendocrine

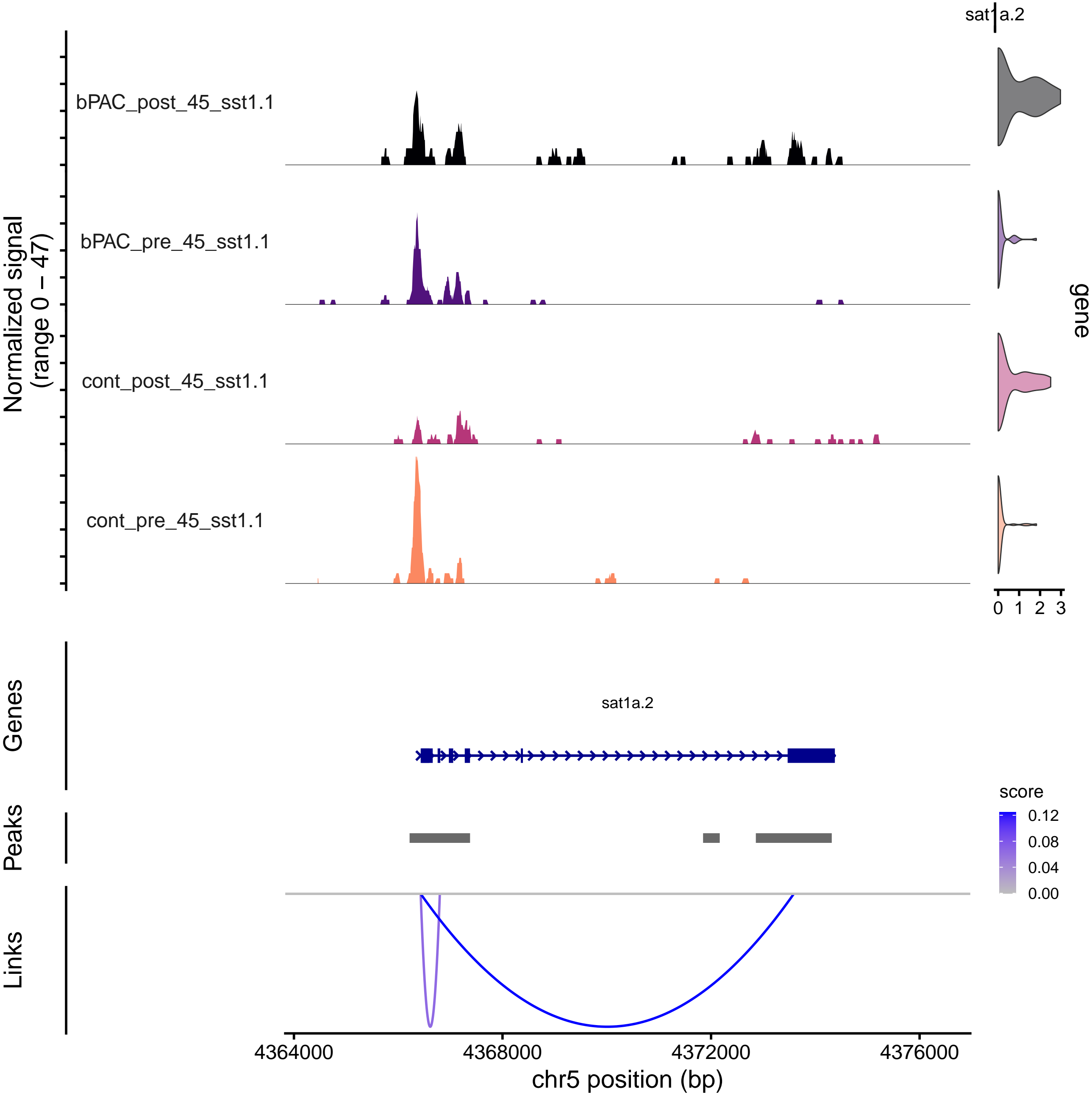

sat1a.2
Normalized signal
(range 0 – 47)
bPAC_post_45_sst1.1
bPAC_pre_45_sst1.1
cont_post_45_sst1.1
cont_pre_45_sst1.1
gene
0 1 2 3
Genes
sat1a.2
Peaks
score
0.12
0.08
0.04
0.00
Links
4364000 4368000 4372000 4376000
chr5 position (bp)

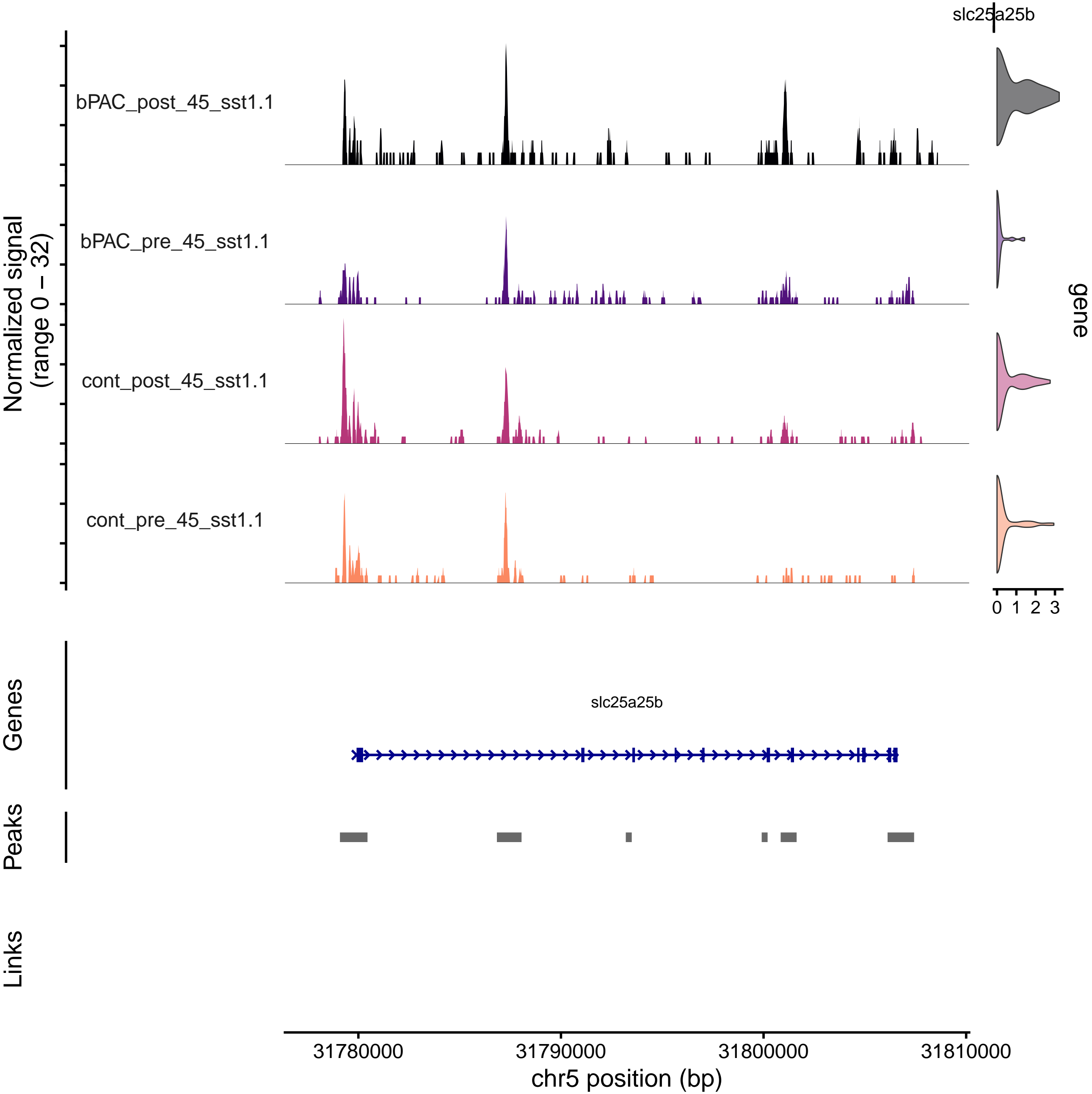

slc25a25b
Normalized signal
(range 0 – 32)
bPAC_post_45_sst1.1
bPAC_pre_45_sst1.1
cont_post_45_sst1.1
cont_pre_45_sst1.1
gene
0 1 2 3
Genes
slc25a25b
Peaks
Links
31780000 31790000 31800000 31810000
chr5 position (bp)

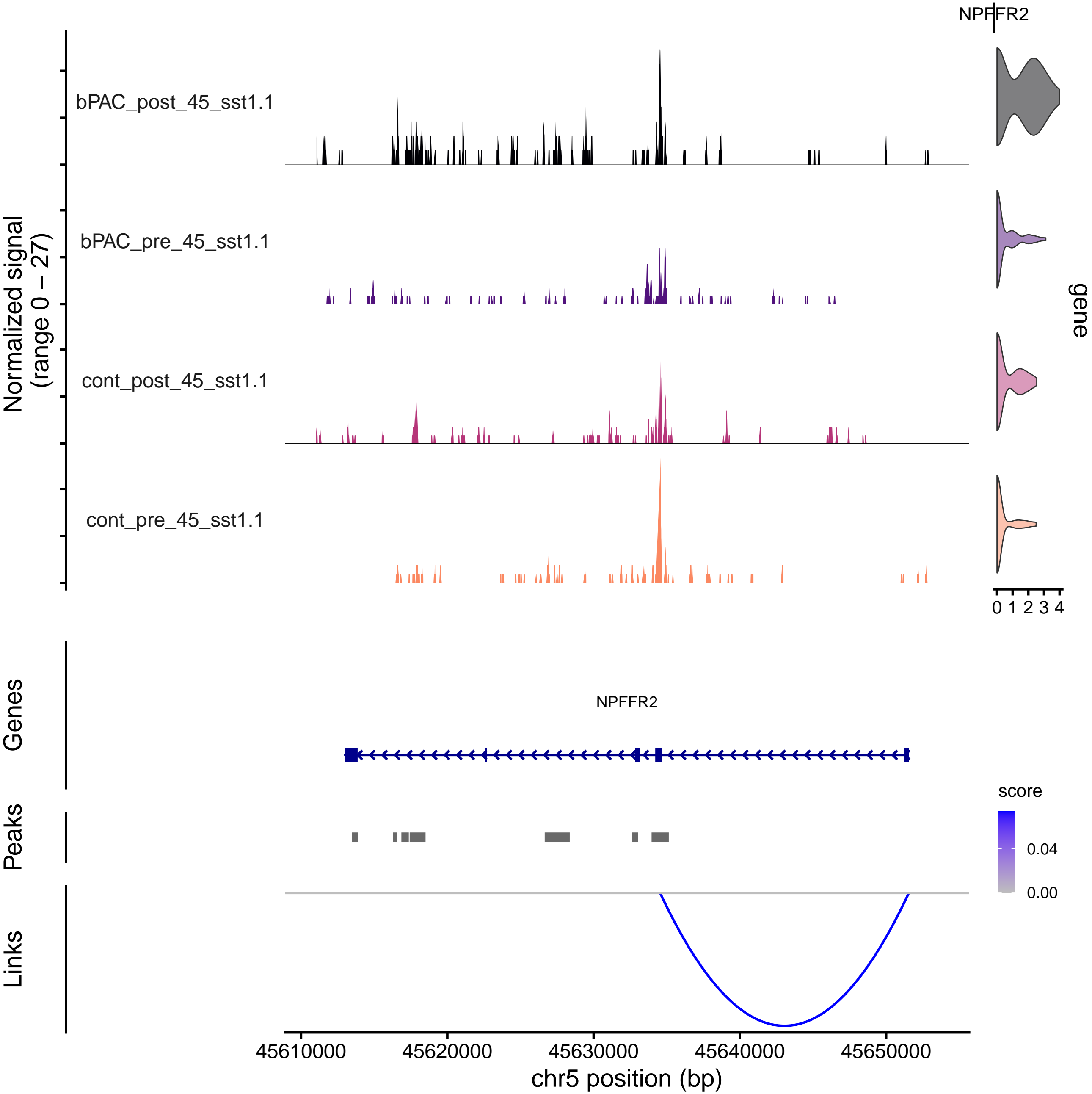

NPFFR2
Normalized signal
(range 0 – 27)
bPAC_post_45_sst1.1
bPAC_pre_45_sst1.1
cont_post_45_sst1.1
cont_pre_45_sst1.1
gene
0 1 2 3 4
Genes
NPFFR2
Peaks
score
0.04
0.00
Links
45610000 45620000 45630000 45640000 45650000
chr5 position (bp)

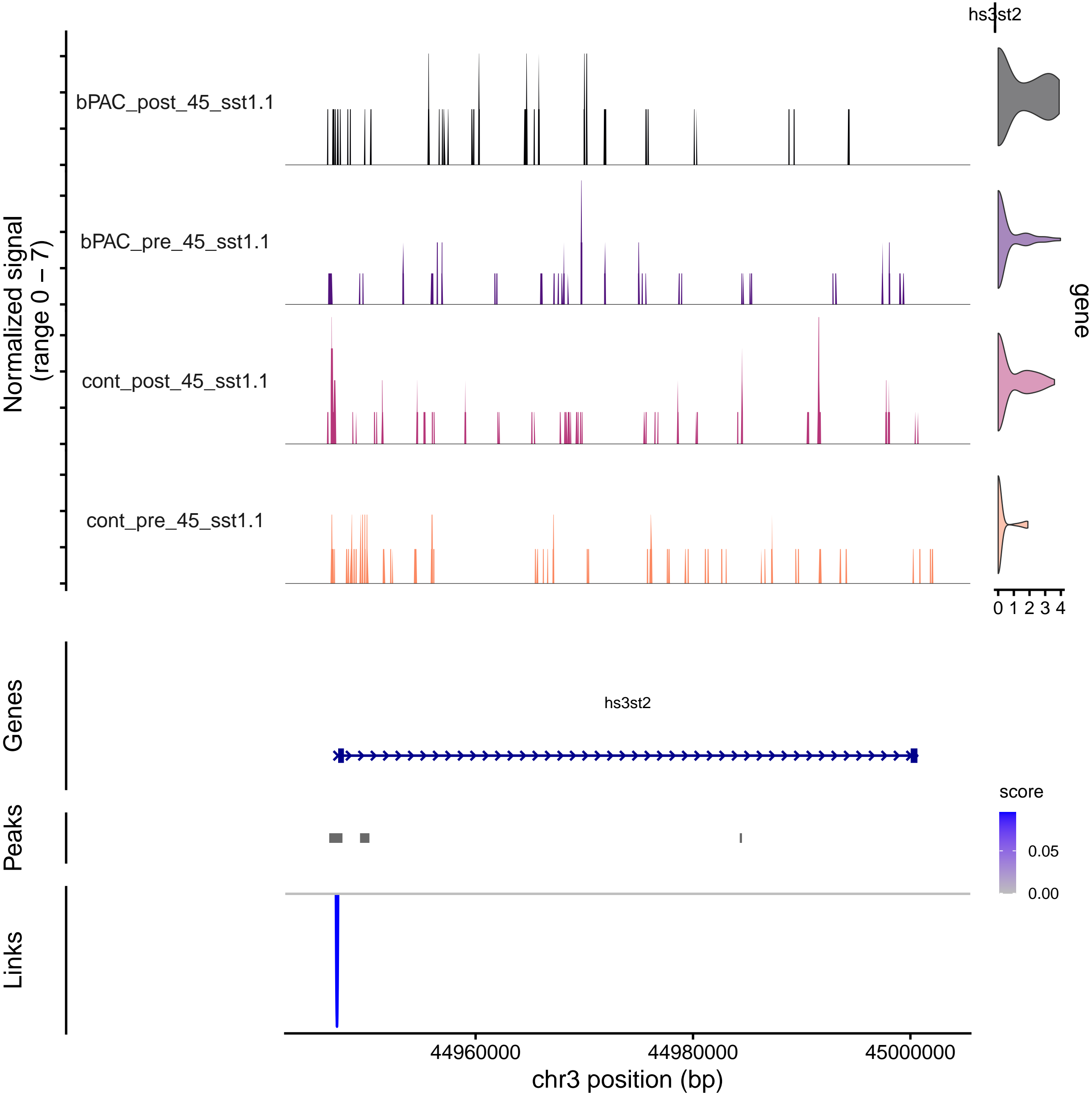

hs3st2
Normalized signal
(range 0 – 7)
bPAC_post_45_sst1.1
bPAC_pre_45_sst1.1
cont_post_45_sst1.1
cont_pre_45_sst1.1
gene
0 1 2 3 4
Genes
hs3st2
Peaks
score
0.05
0.00
Links
44960000
44980000
45000000
chr3 position (bp)

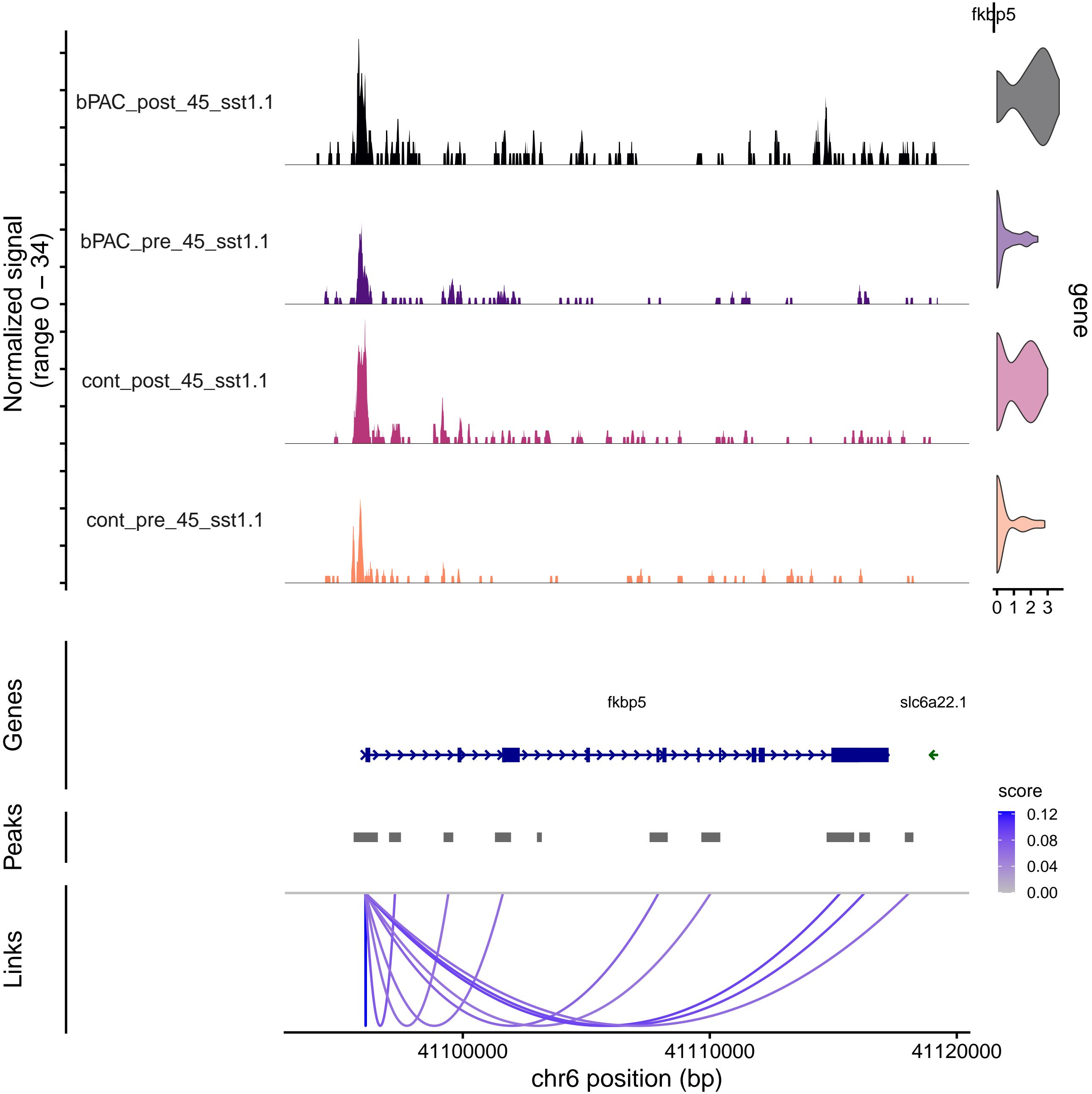

fkbp5
Normalized signal
(range 0 – 34)
bPAC_post_45_sst1.1
bPAC_pre_45_sst1.1
cont_post_45_sst1.1
cont_pre_45_sst1.1
gene
0 1 2 3
Genes
fkbp5
slc6a22.1
Peaks
score
0.12
0.08
0.04
0.00
Links
41100000
41110000
41120000
chr6 position (bp)

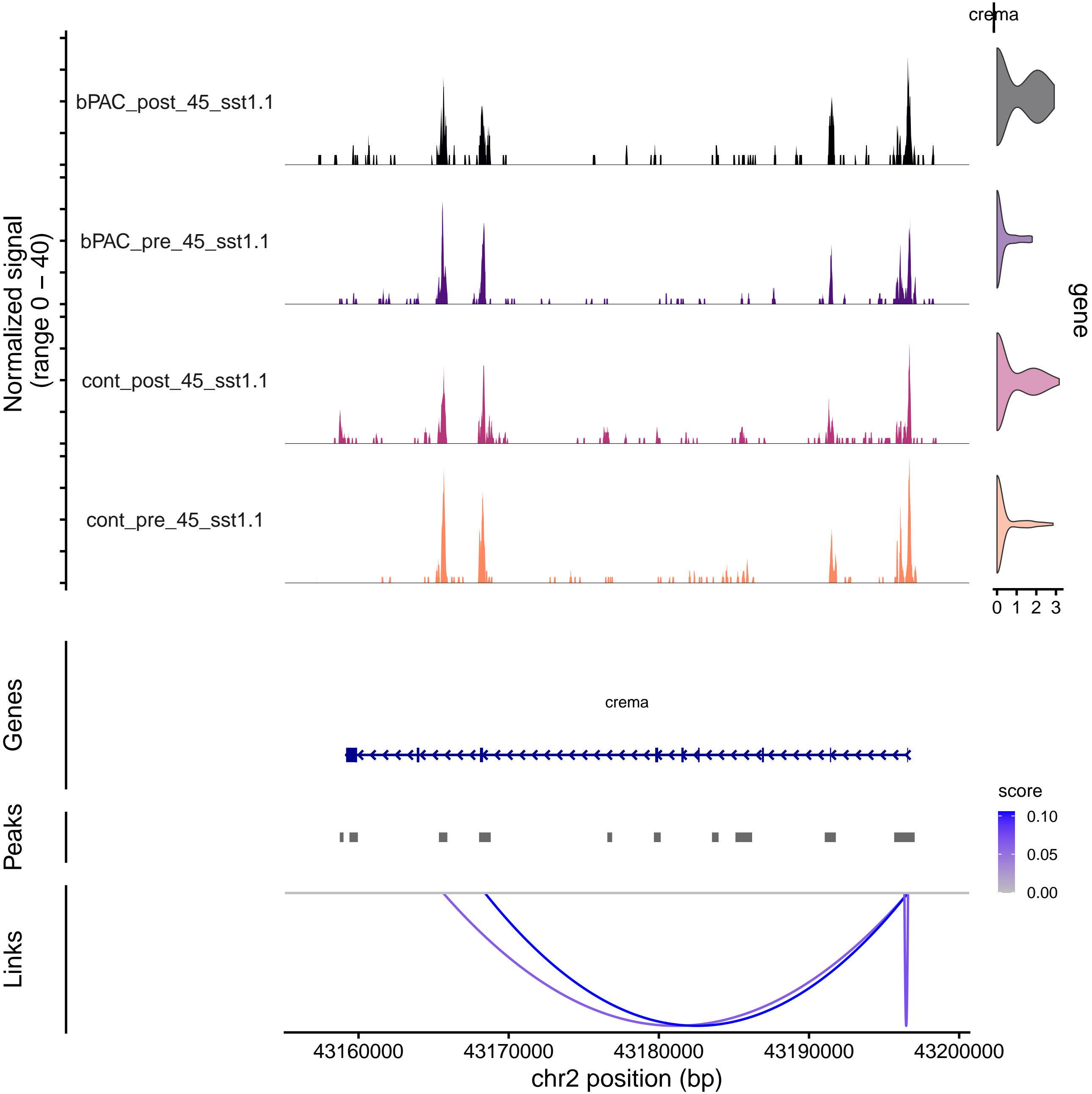

crema
Normalized signal
(range 0 – 40)
bPAC_post_45_sst1.1
bPAC_pre_45_sst1.1
cont_post_45_sst1.1
cont_pre_45_sst1.1
gene
0 1 2 3
Genes
crema
Peaks
score
0.10
0.05
0.00
Links
43160000 43170000 43180000 43190000 43200000
chr2 position (bp)

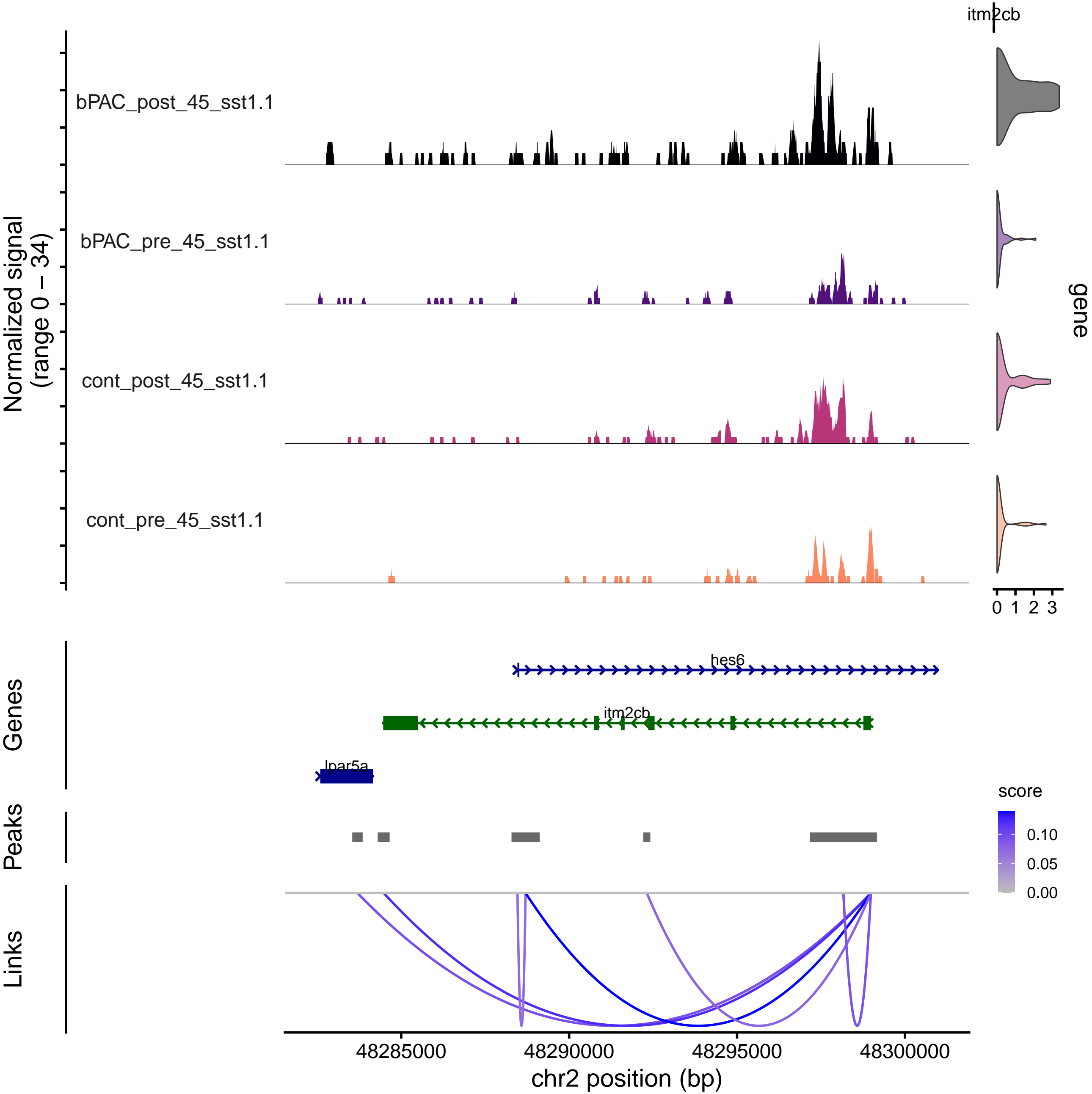

itm2cb
Normalized signal
(range 0 – 34)
bPAC_post_45_sst1.1
bPAC_pre_45_sst1.1
cont_post_45_sst1.1
cont_pre_45_sst1.1
gene
0 1 2 3
Genes
hes6
itm2cb
lpar5a
Peaks
score
0.10
0.05
0.00
Links
48285000 48290000 48295000 48300000
chr2 position (bp)

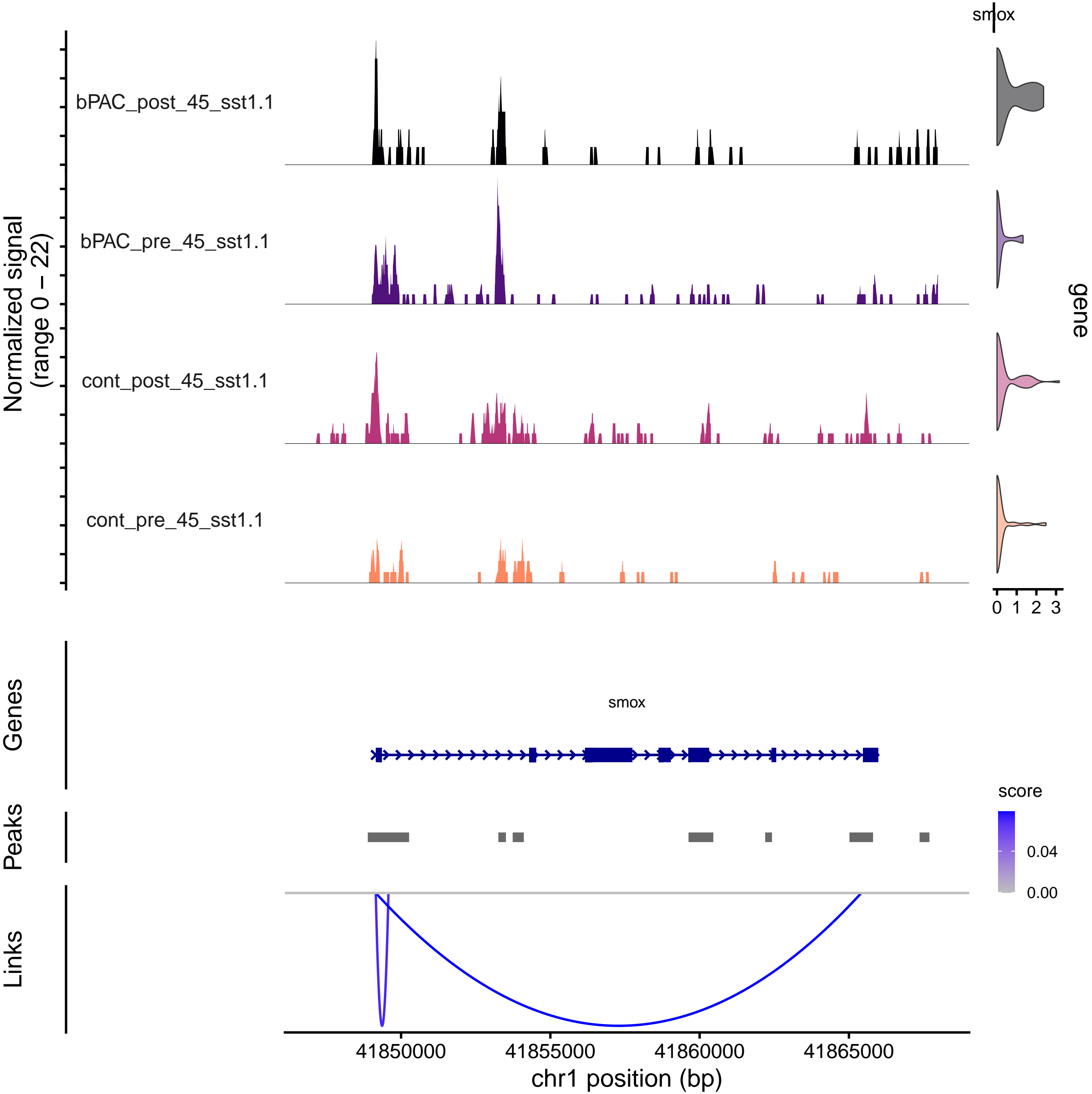

smox
Normalized signal
(range 0 – 22)
bPAC_post_45_sst1.1
bPAC_pre_45_sst1.1
cont_post_45_sst1.1
cont_pre_45_sst1.1
gene
0 1 2 3
Genes
smox
Peaks
score
0.04
0.00
Links
41850000 41855000 41860000 41865000
chr1 position (bp)

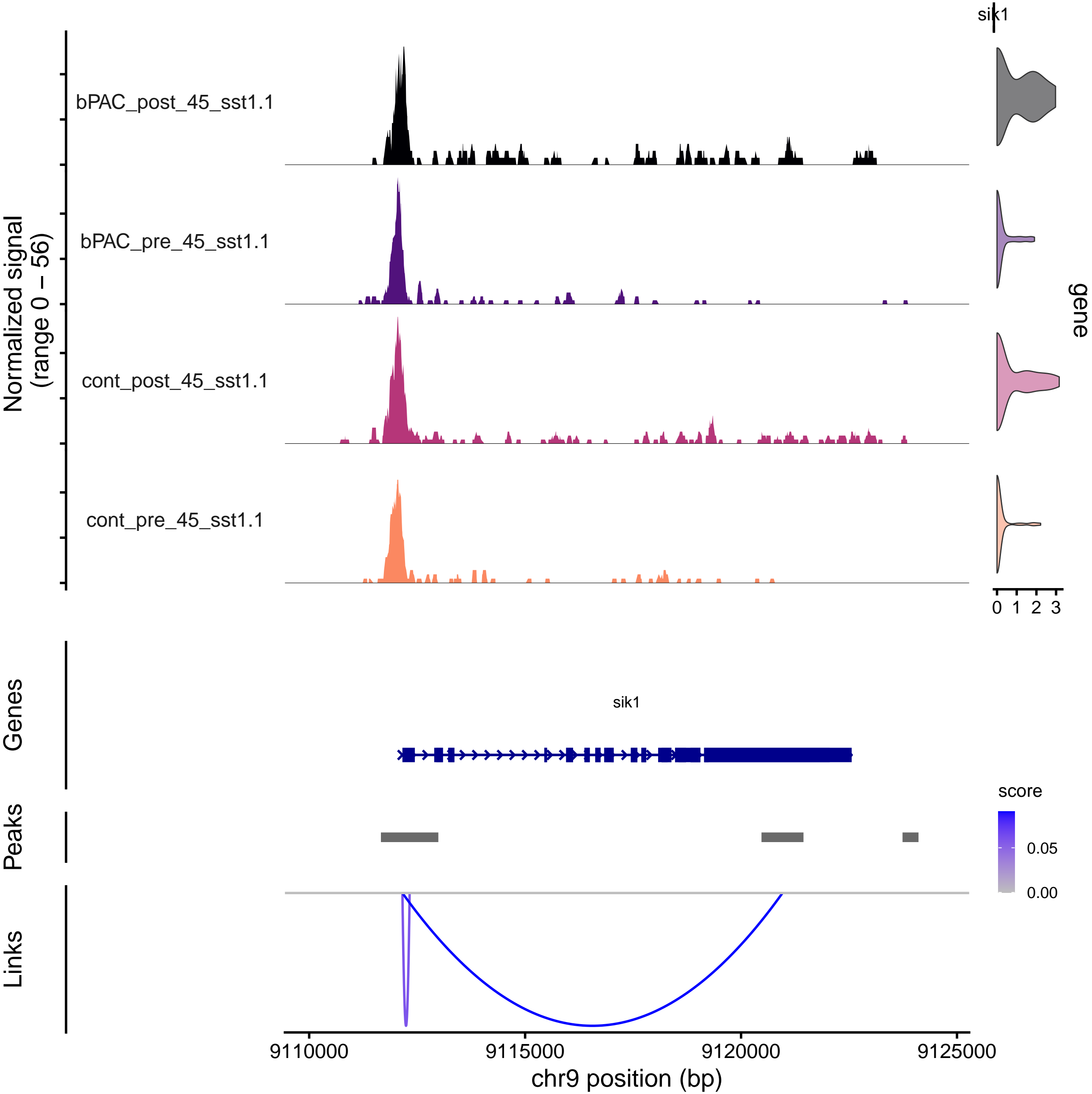

sik1
Normalized signal
(range 0 – 56)
bPAC_post_45_sst1.1
bPAC_pre_45_sst1.1
cont_post_45_sst1.1
cont_pre_45_sst1.1
gene
0 1 2 3
Genes
sik1
Peaks
Links
score
0.05
0.00
9110000 9115000 9120000 9125000
chr9 position (bp)

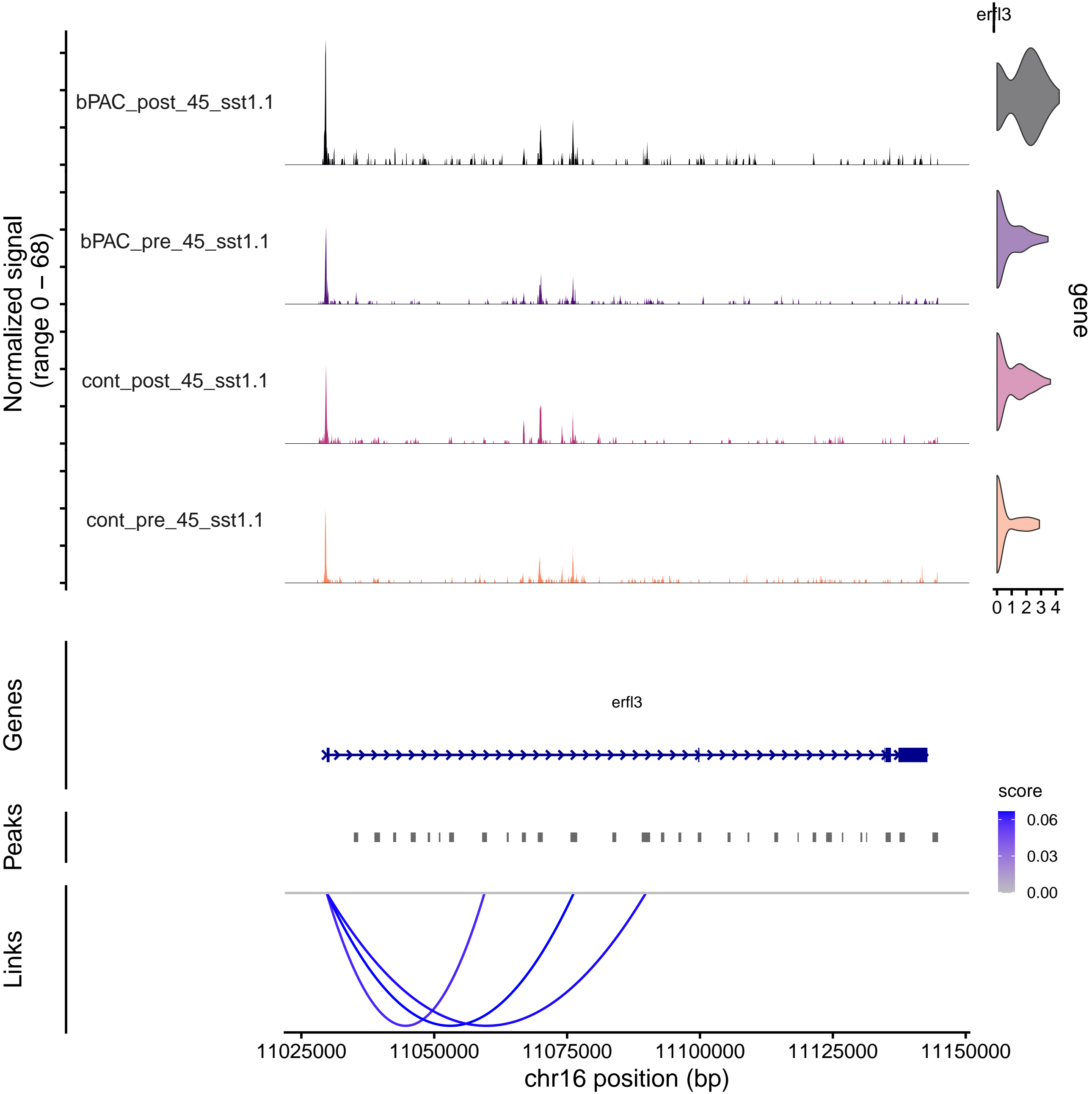

erfl3
Normalized signal
(range 0 – 68)
bPAC_post_45_sst1.1
bPAC_pre_45_sst1.1
cont_post_45_sst1.1
cont_pre_45_sst1.1
gene
0 1 2 3 4
Genes
erfl3
Peaks
score
0.06
0.03
0.00
Links
11025000 11050000 11075000 11100000 11125000 11150000
chr16 position (bp)

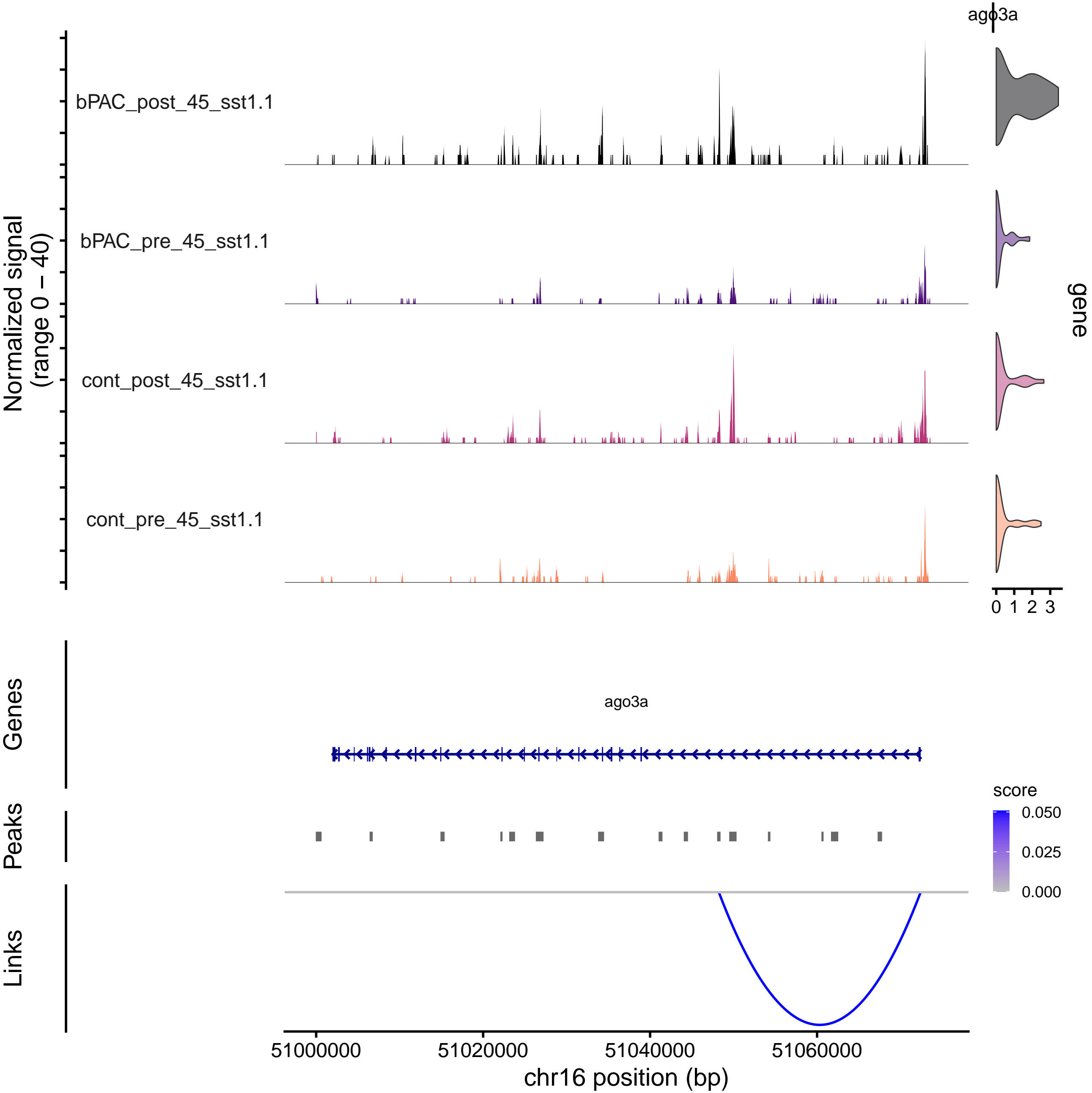

ago3a
Normalized signal
(range 0 – 40)
bPAC_post_45_sst1.1
bPAC_pre_45_sst1.1
cont_post_45_sst1.1
cont_pre_45_sst1.1
gene
0 1 2 3
Genes
ago3a
Peaks
Links
score
0.050
0.025
0.000
51000000
51020000
51040000
51060000
chr16 position (bp)

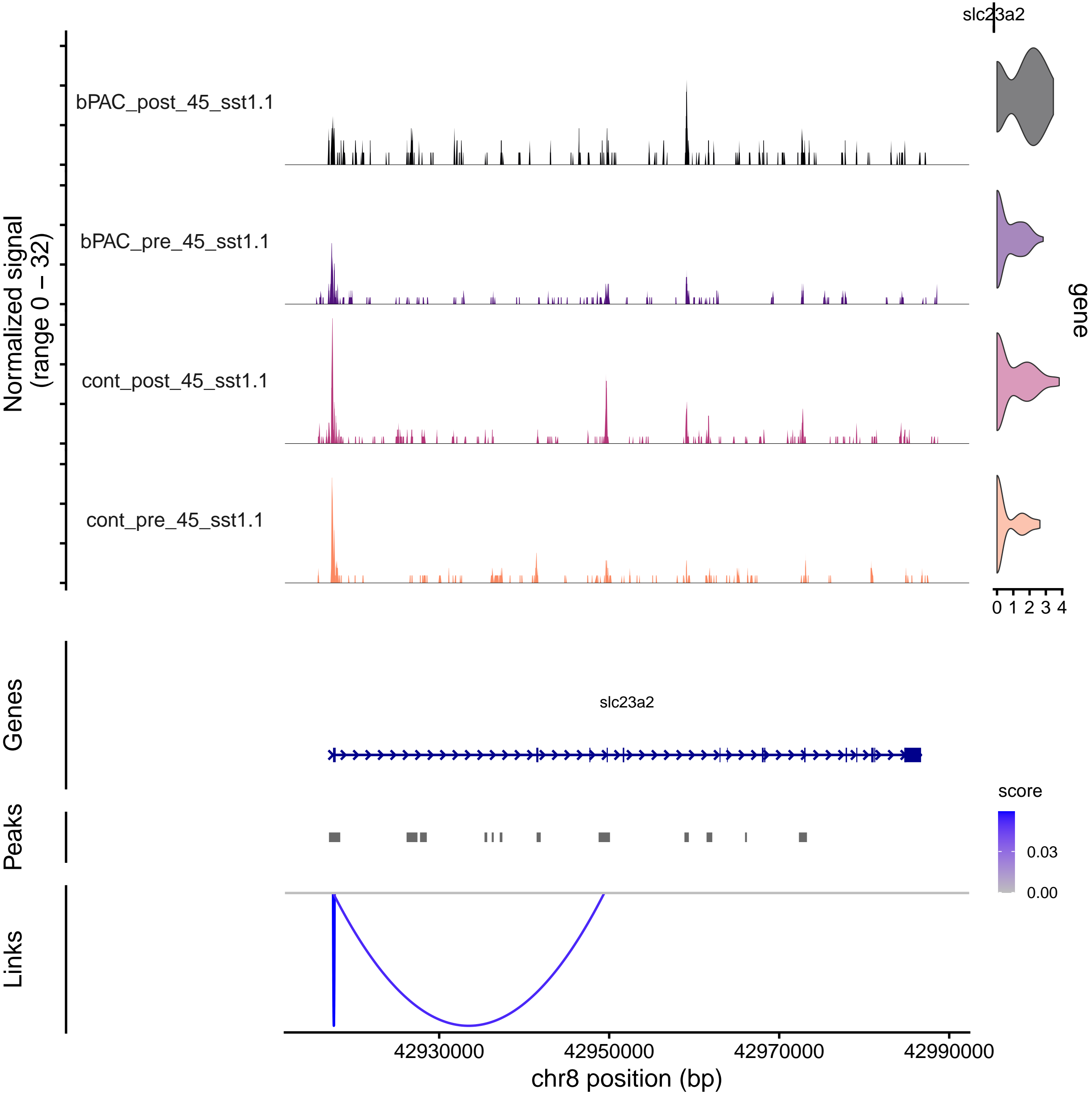

slc23a2
Normalized signal
(range 0 – 32)
bPAC_post_45_sst1.1
bPAC_pre_45_sst1.1
cont_post_45_sst1.1
cont_pre_45_sst1.1
gene
0 1 2 3 4
Genes
slc23a2
Peaks
score
0.03
0.00
Links
42930000
42950000
42970000
42990000
chr8 position (bp)

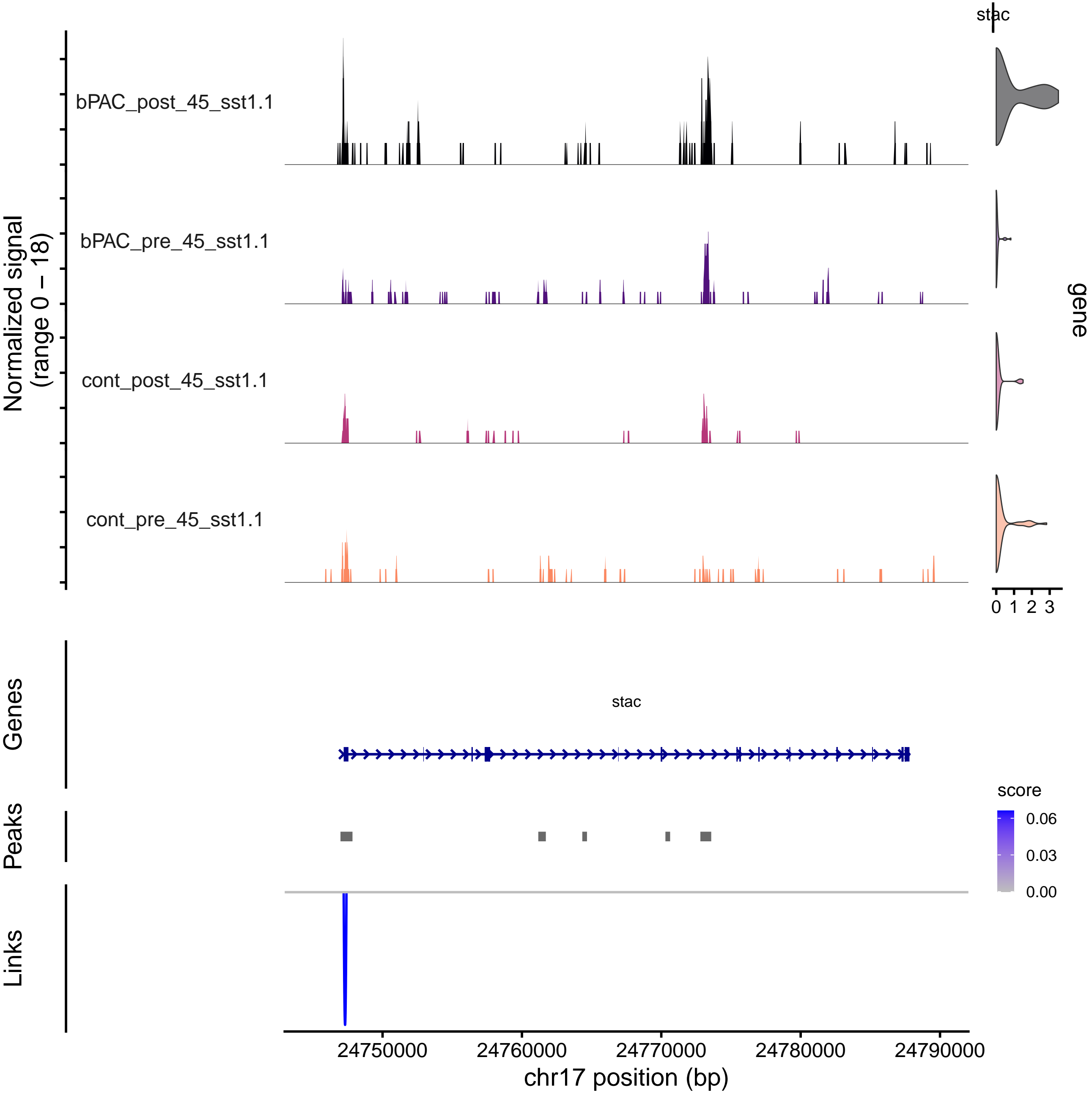

Normalized signal
(range 0 – 18)
bPAC_post_45_sst1.1
bPAC_pre_45_sst1.1
cont_post_45_sst1.1
cont_pre_45_sst1.1
stac
gene
0 1 2 3
Genes
stac
Peaks
Links
score
0.06
0.03
0.00
24750000
24760000
24770000
24780000
24790000
chr17 position (bp)

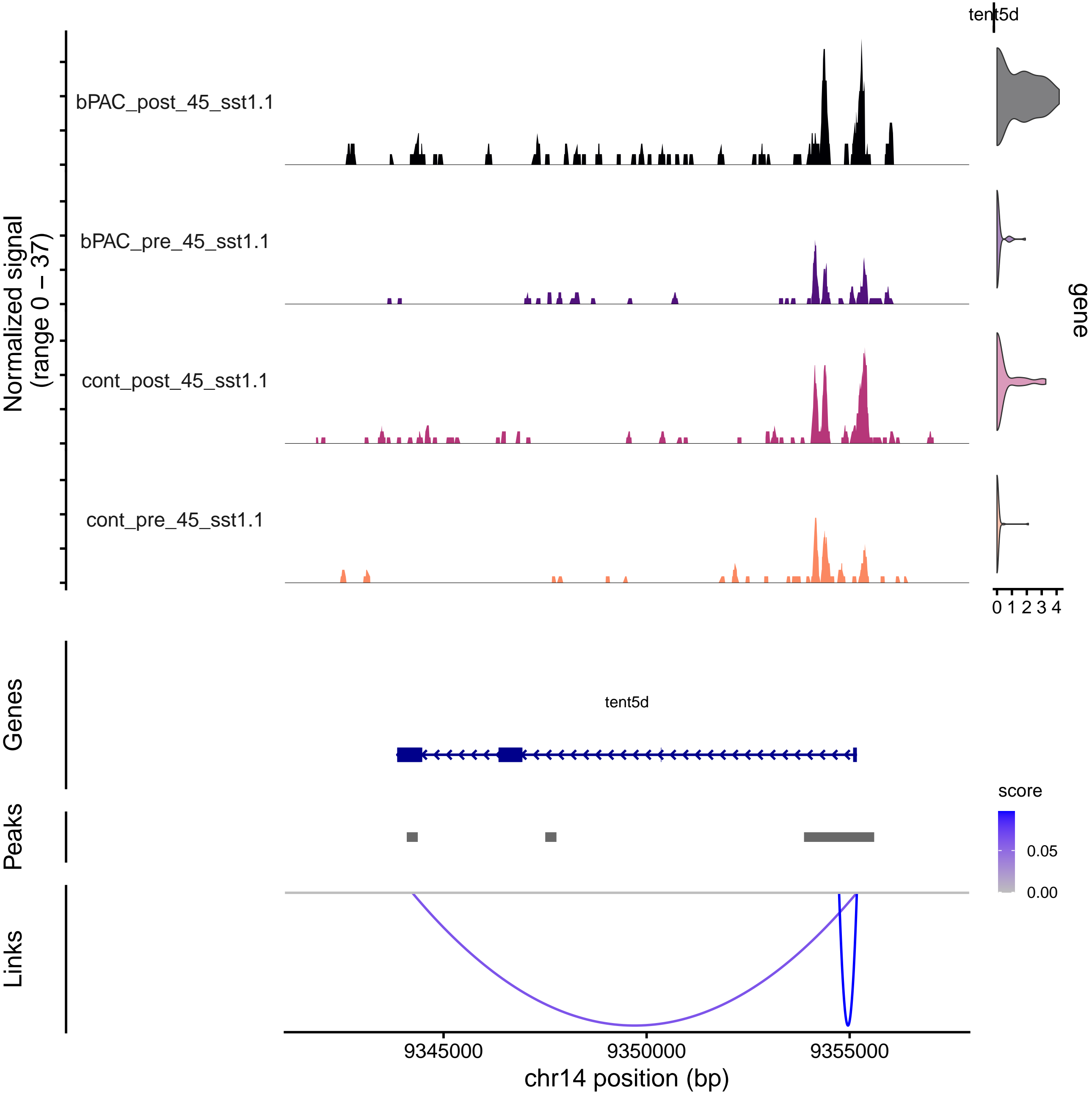

tent5d
Normalized signal
(range 0 – 37)
bPAC_post_45_sst1.1
bPAC_pre_45_sst1.1
cont_post_45_sst1.1
cont_pre_45_sst1.1
gene
0 1 2 3 4
Genes
tent5d
Peaks
score
0.05
0.00
Links
9345000
9350000
9355000
chr14 position (bp)

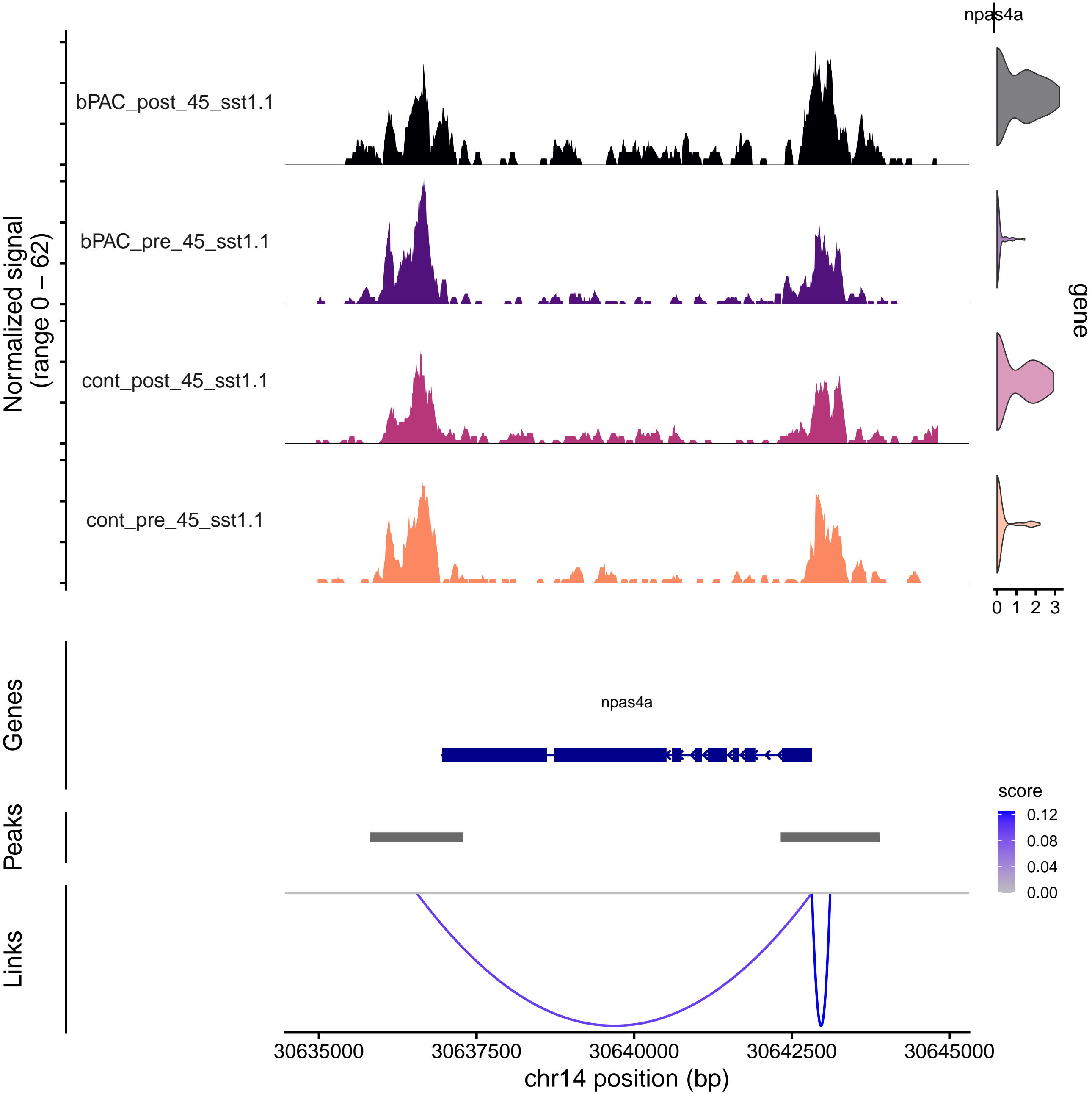

npas4a
Normalized signal
(range 0 – 62)
bPAC_post_45_sst1.1
bPAC_pre_45_sst1.1
cont_post_45_sst1.1
cont_pre_45_sst1.1
gene
0 1 2 3
Genes
npas4a
Peaks
score
0.12
0.08
0.04
0.00
Links
30635000 30637500 30640000 30642500 30645000
chr14 position (bp)

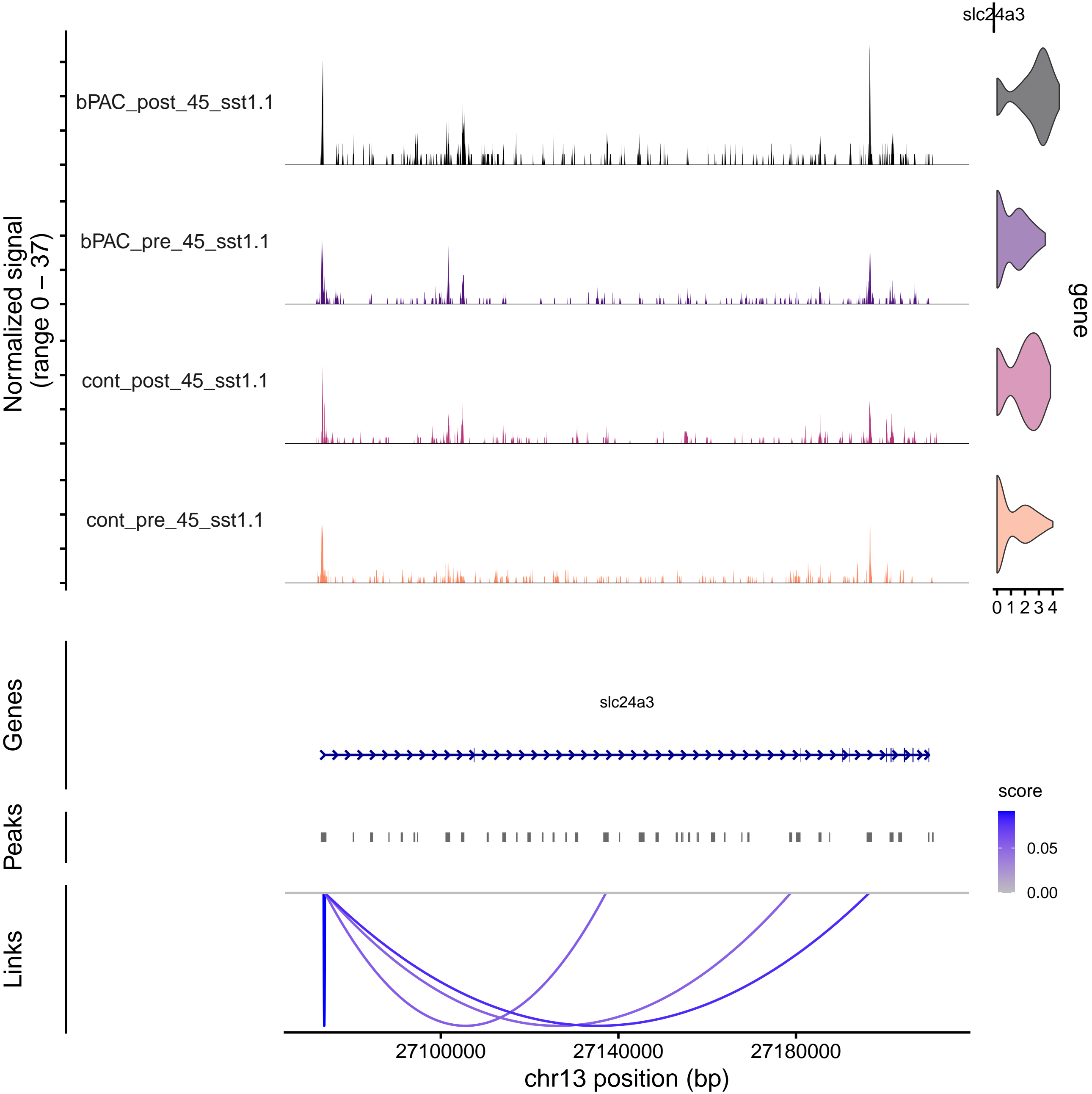

slc24a3
Normalized signal
(range 0 – 37)
bPAC_post_45_sst1.1
bPAC_pre_45_sst1.1
cont_post_45_sst1.1
cont_pre_45_sst1.1
gene
0 1 2 3 4
Genes
slc24a3
Peaks
score
0.05
0.00
Links
27100000
27140000
27180000
chr13 position (bp)

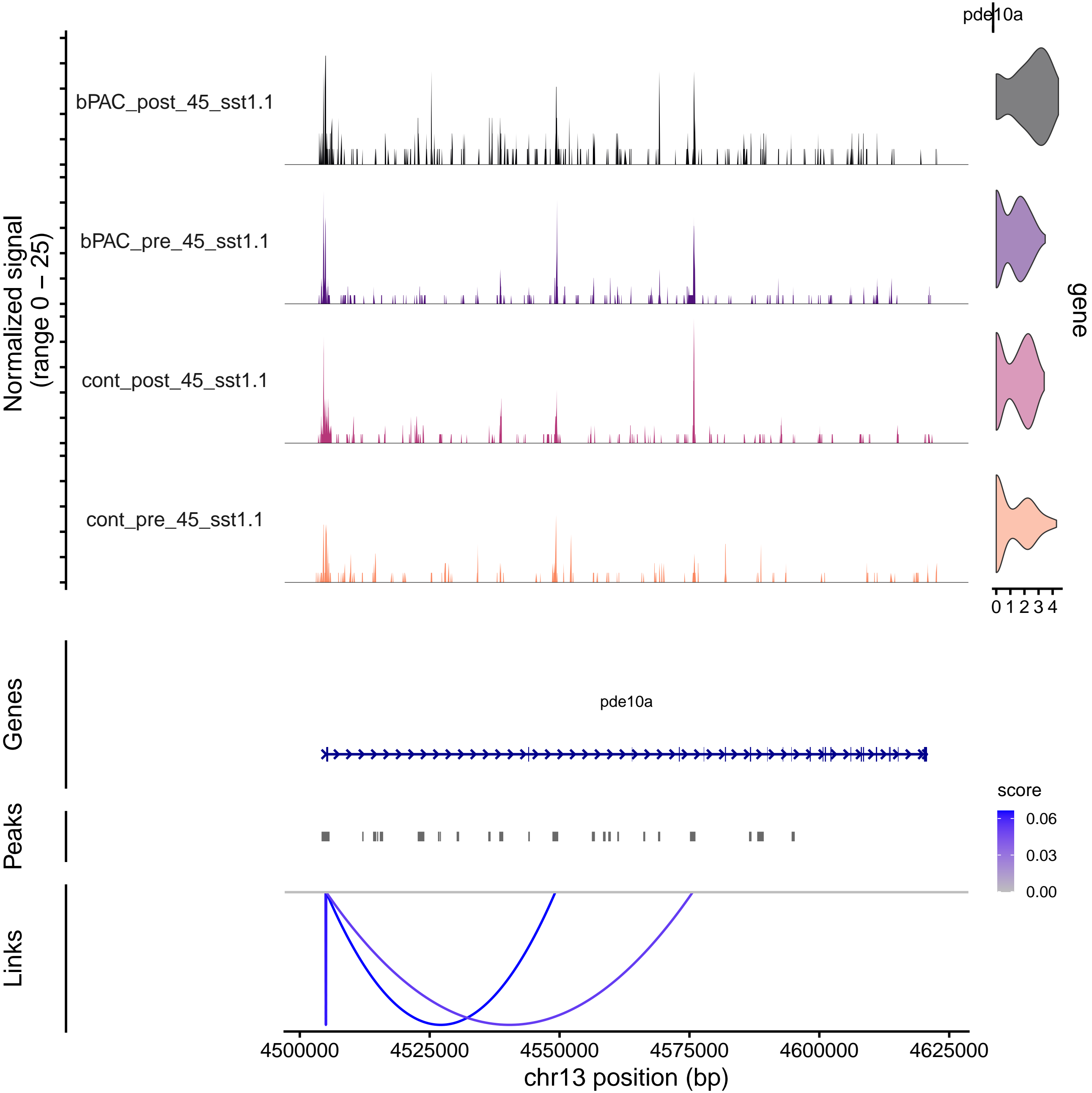

pde10a
Normalized signal
(range 0 – 25)
bPAC_post_45_sst1.1
bPAC_pre_45_sst1.1
cont_post_45_sst1.1
cont_pre_45_sst1.1
gene
0 1 2 3 4
Genes
pde10a
Peaks
score
0.06
0.03
0.00
Links
4500000 4525000 4550000 4575000 4600000 4625000
chr13 position (bp)

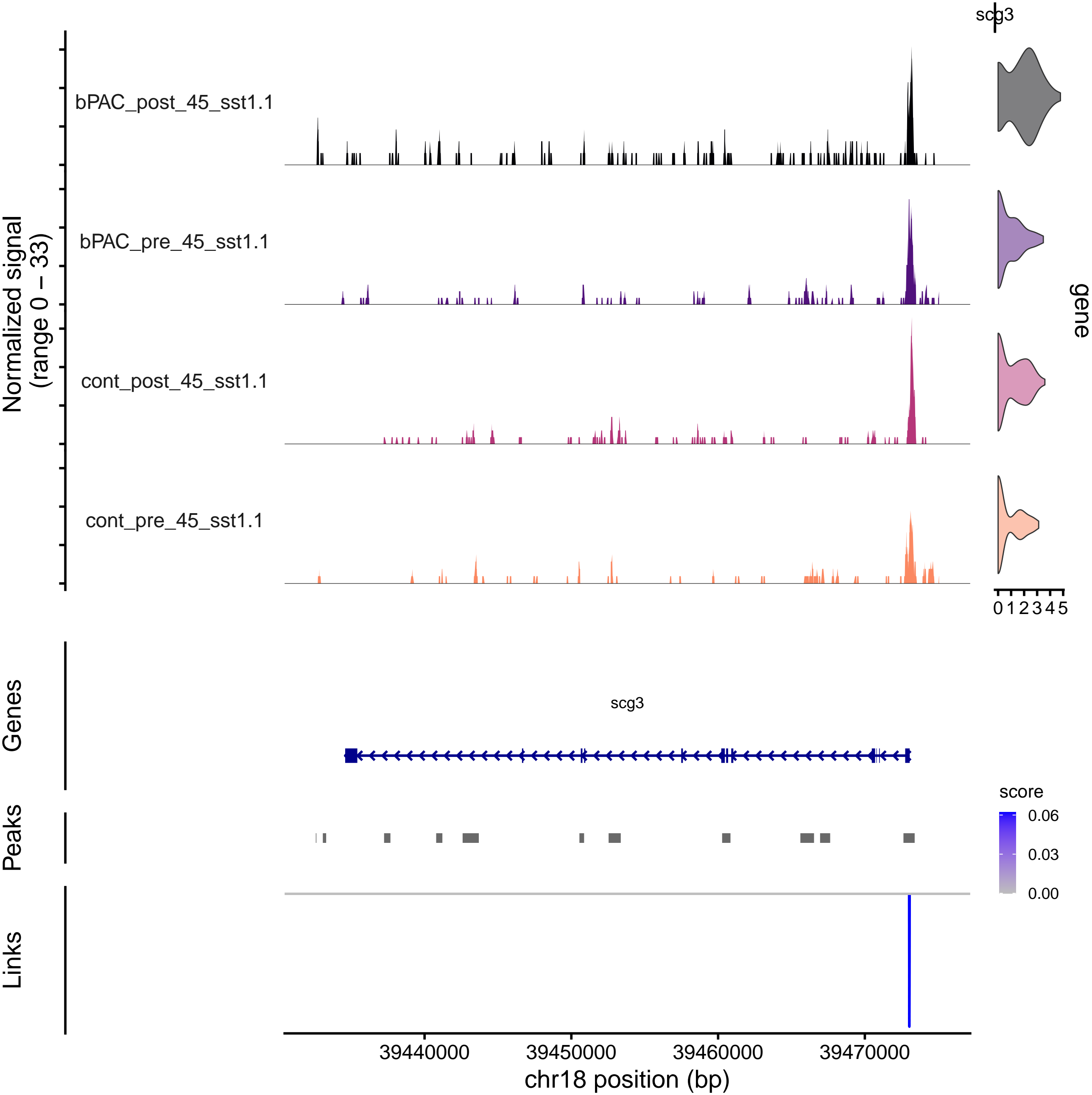

scg3
Normalized signal
(range 0 – 33)
bPAC_post_45_sst1.1
bPAC_pre_45_sst1.1
cont_post_45_sst1.1
cont_pre_45_sst1.1
gene
0 1 2 3 4 5
Genes
scg3
Peaks
Links
score
0.06
0.03
0.00
39440000
39450000
39460000
39470000
chr18 position (bp)

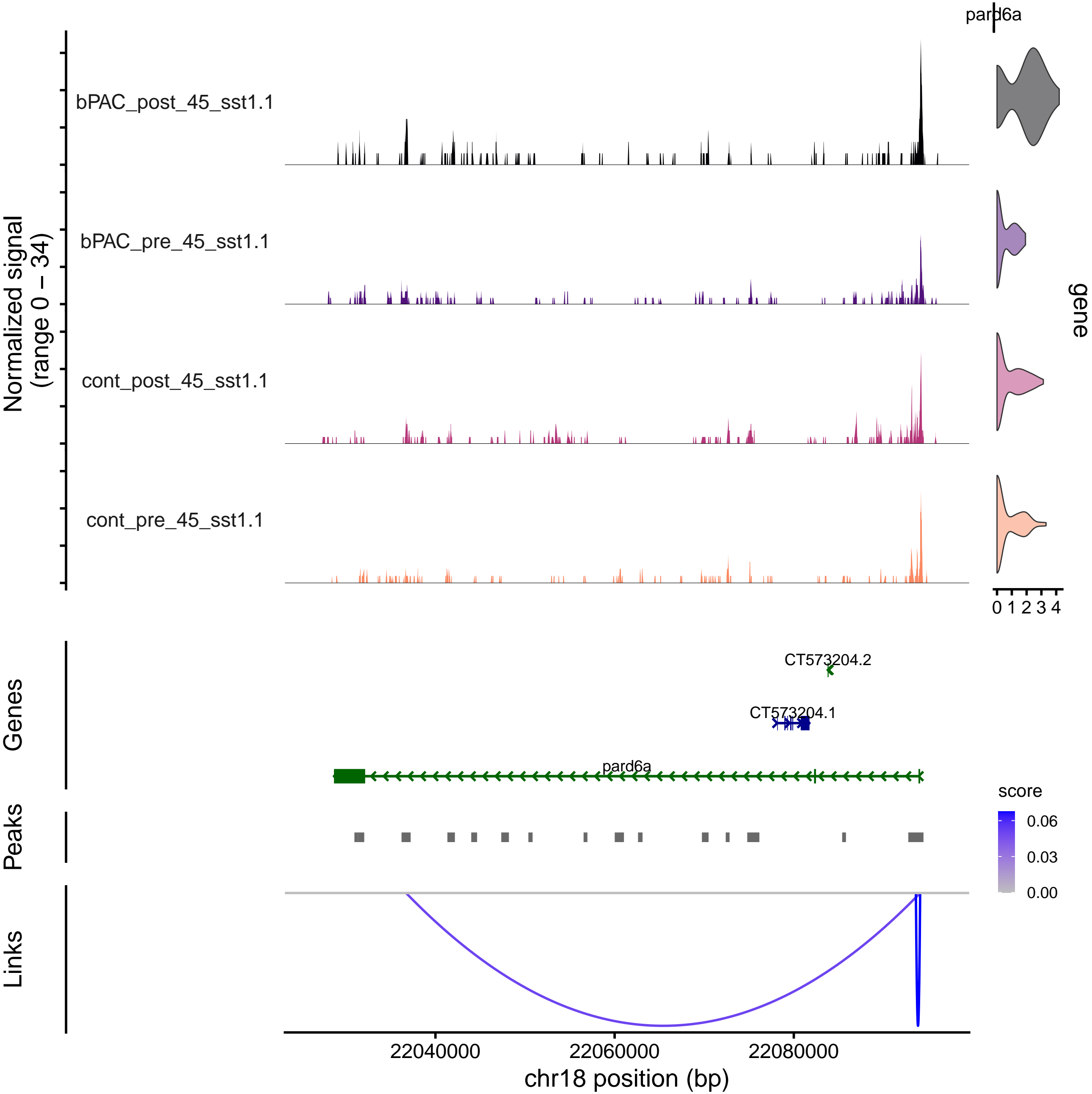

pard6a
Normalized signal
(range 0 – 34)
bPAC_post_45_sst1.1
bPAC_pre_45_sst1.1
cont_post_45_sst1.1
cont_pre_45_sst1.1
gene
0 1 2 3 4
Genes
CT573204.2
CT573204.1
pard6a
Peaks
Links
score
0.06
0.03
0.00
22040000
22060000
22080000
chr18 position (bp)

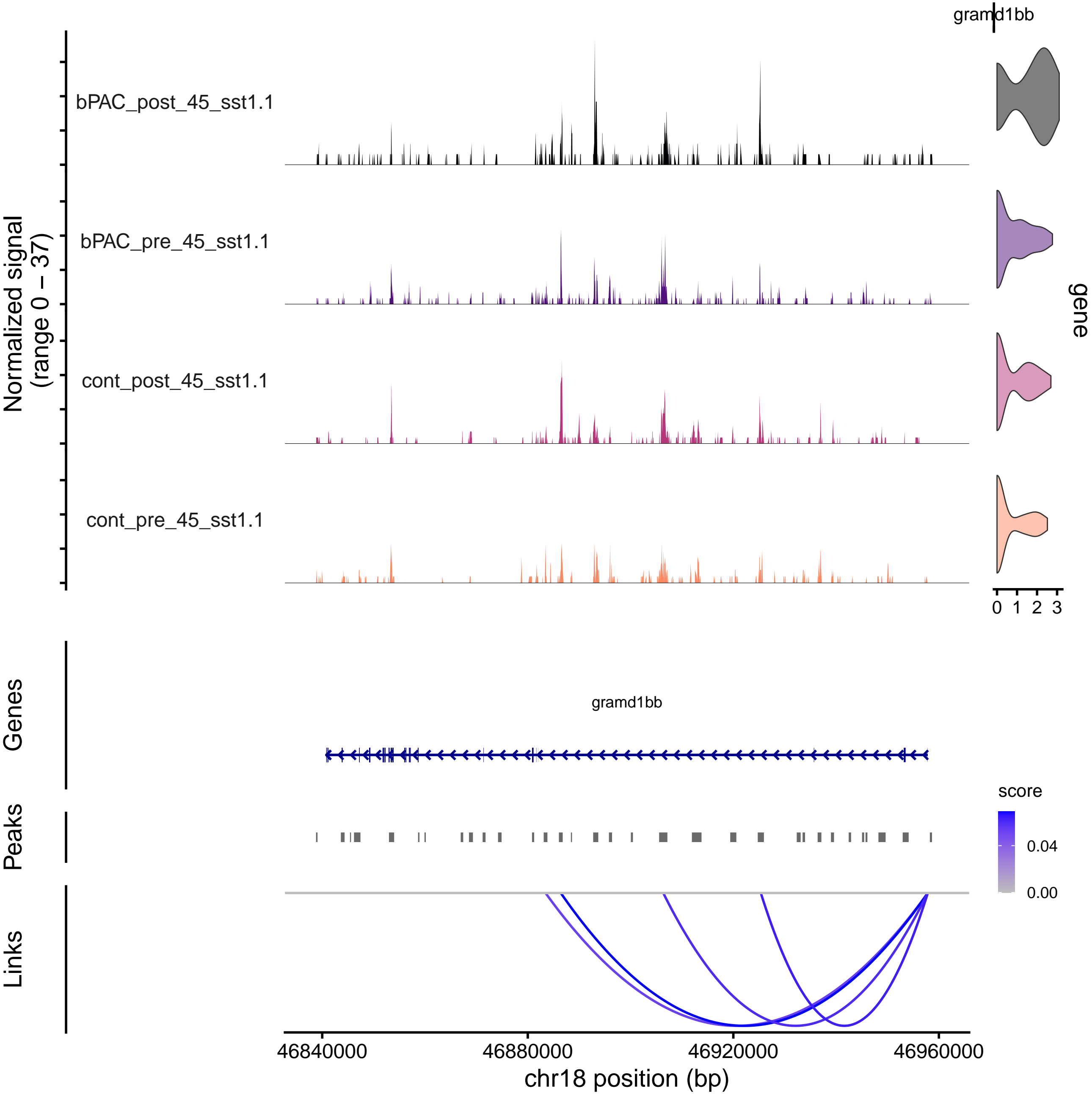

gramd1bb
Normalized signal
(range 0 – 37)
bPAC_post_45_sst1.1
bPAC_pre_45_sst1.1
cont_post_45_sst1.1
cont_pre_45_sst1.1
gene
0 1 2 3
Genes
gramd1bb
Peaks
score
0.04
0.00
Links
46840000 46880000 46920000 46960000
chr18 position (bp)

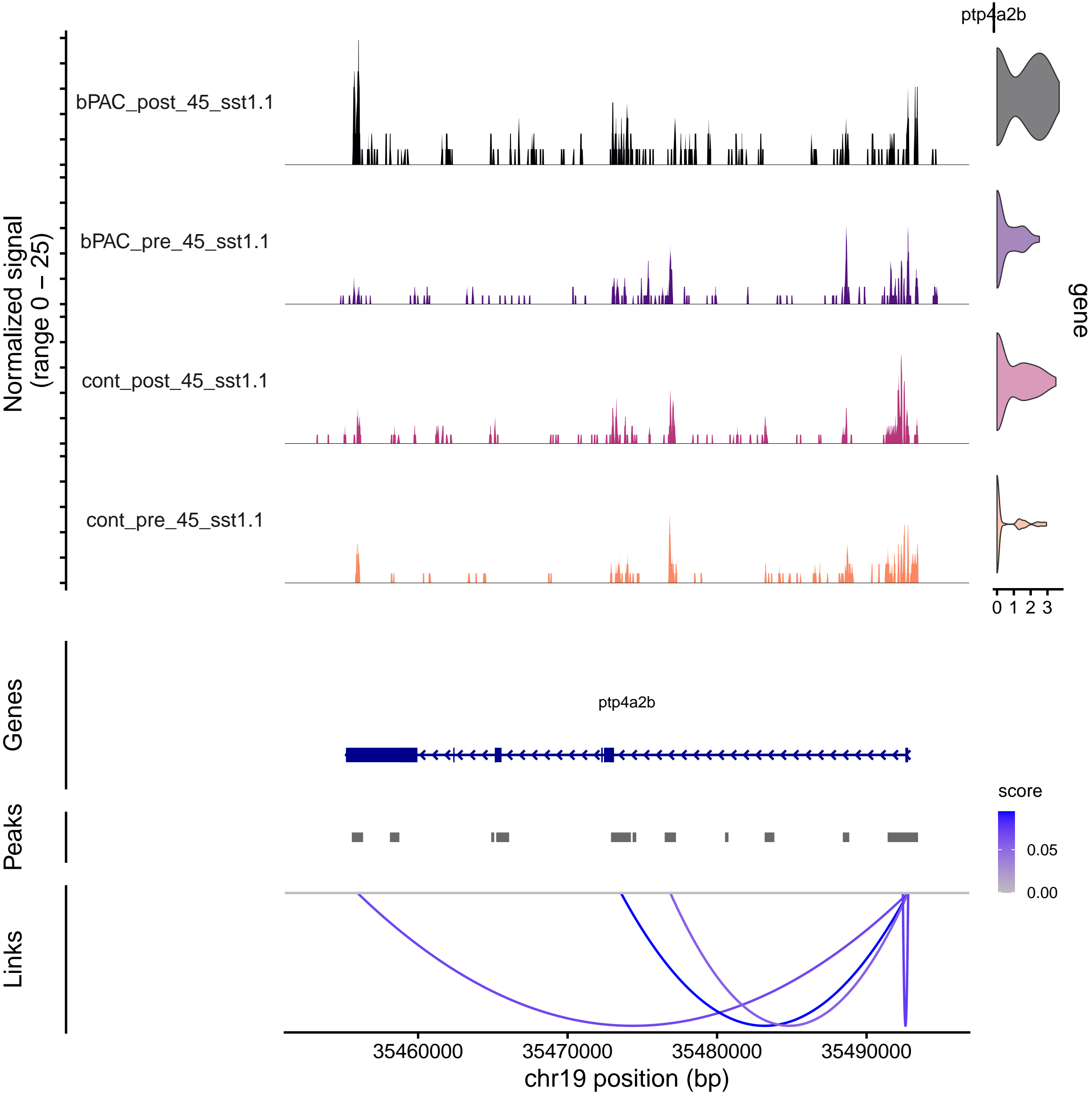

ptp4a2b
Normalized signal
(range 0 – 25)
bPAC_post_45_sst1.1
bPAC_pre_45_sst1.1
cont_post_45_sst1.1
cont_pre_45_sst1.1
gene
0 1 2 3
Genes
ptp4a2b
Peaks
score
0.05
0.00
Links
35460000
35470000
35480000
35490000
chr19 position (bp)

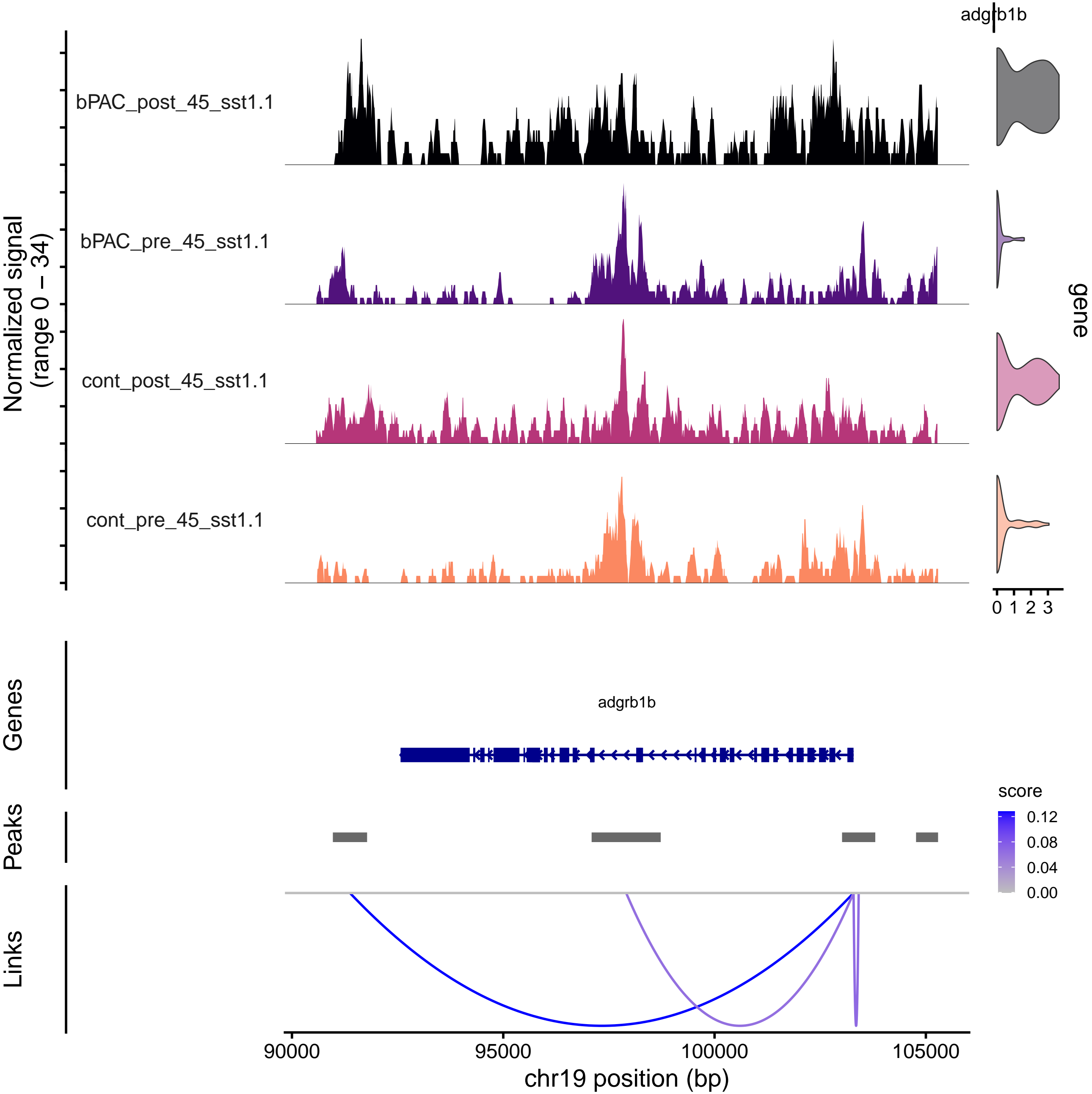

adgrb1b
Normalized signal
(range 0 – 34)
bPAC_post_45_sst1.1
bPAC_pre_45_sst1.1
cont_post_45_sst1.1
cont_pre_45_sst1.1
gene
0 1 2 3
Genes
adgrb1b
Peaks
score
0.12
0.08
0.04
0.00
Links
90000 95000 100000 105000
chr19 position (bp)

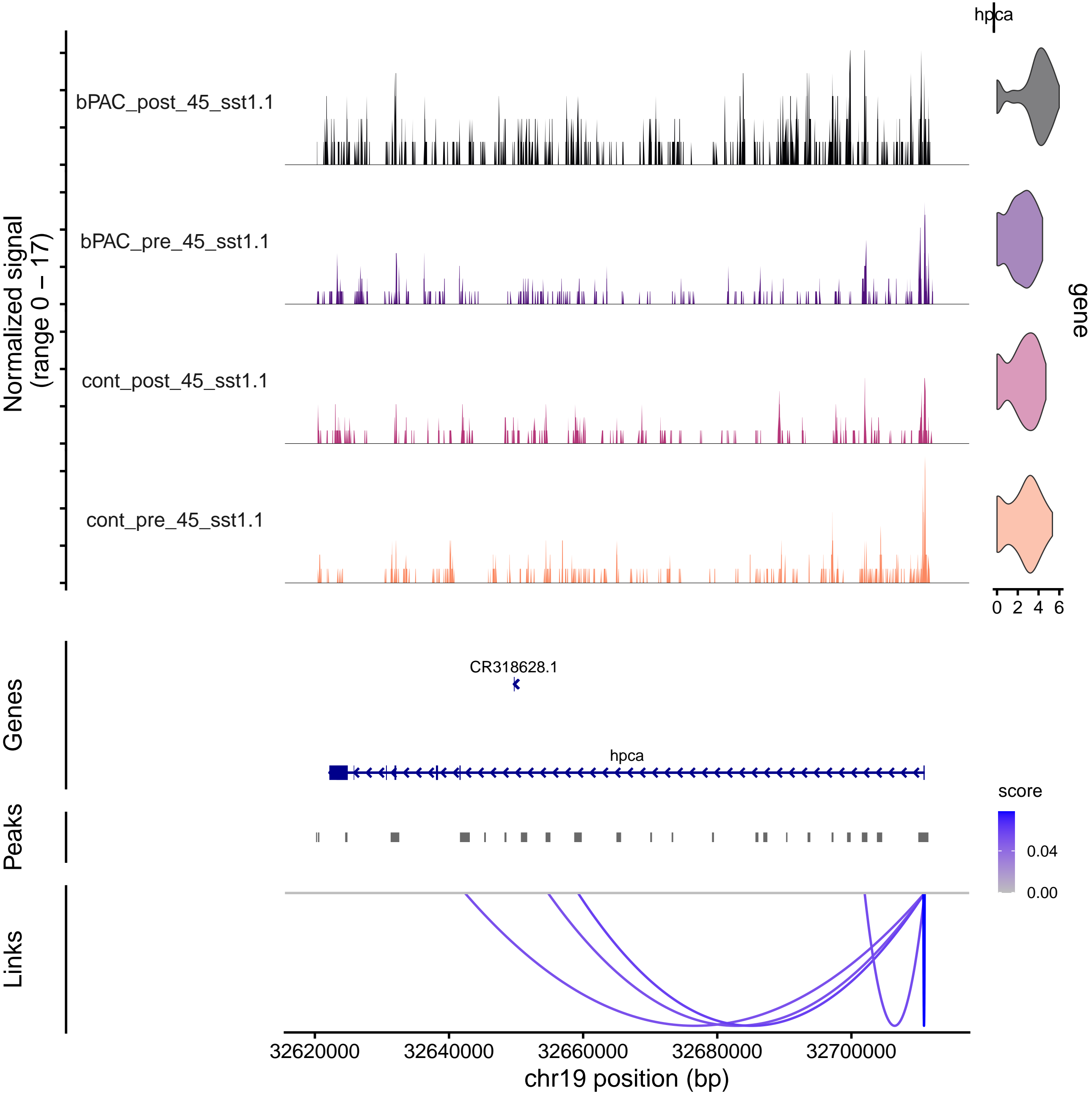

hpca
Normalized signal
(range 0 – 17)
bPAC_post_45_sst1.1
bPAC_pre_45_sst1.1
cont_post_45_sst1.1
cont_pre_45_sst1.1
gene
0 2 4 6
Genes
CR318628.1
hpca
Peaks
score
0.04
0.00
Links
32620000 32640000 32660000 32680000 32700000
chr19 position (bp)

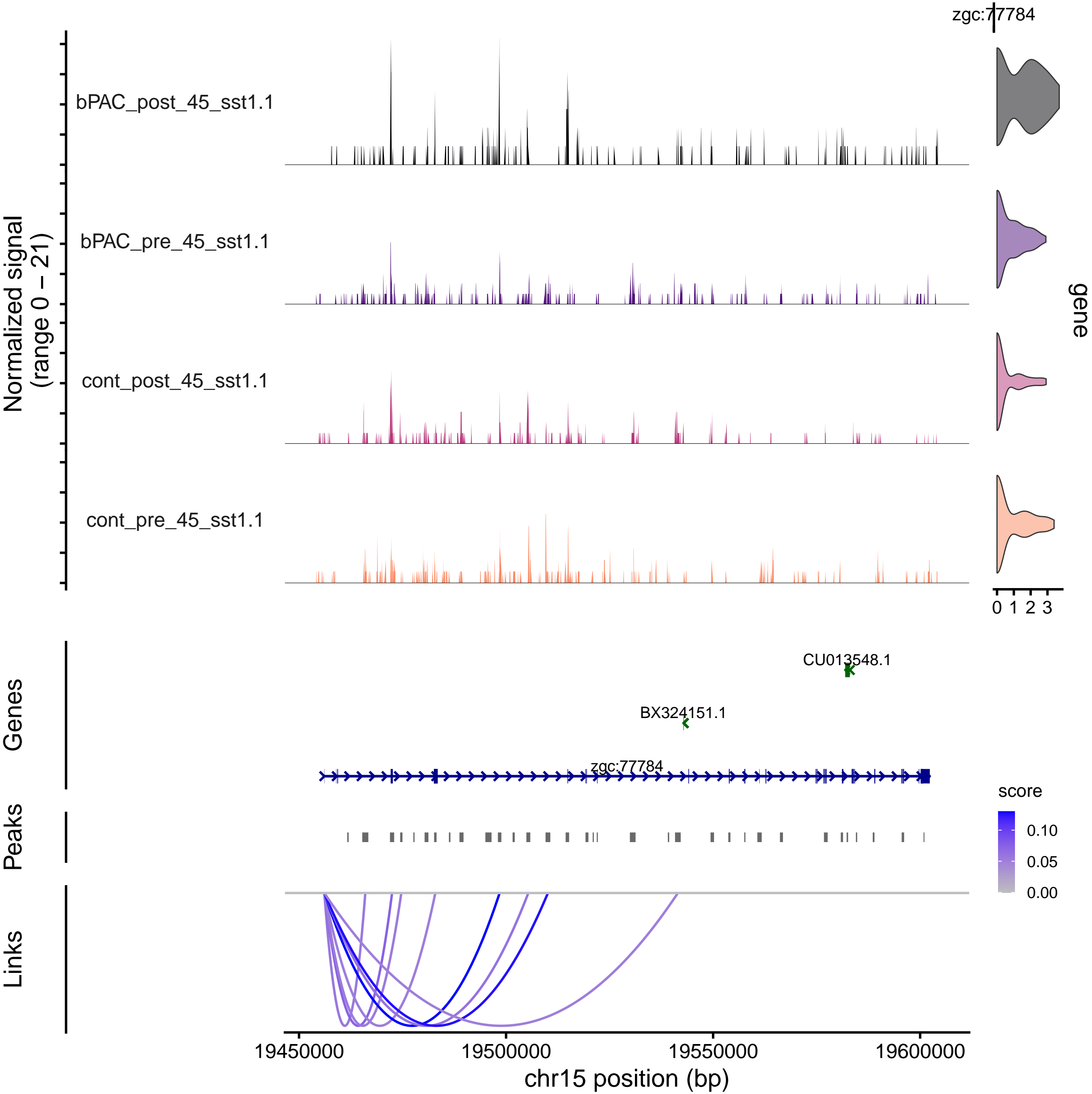

zgc:77784
Normalized signal
(range 0 – 21)
bPAC_post_45_sst1.1
bPAC_pre_45_sst1.1
cont_post_45_sst1.1
cont_pre_45_sst1.1
gene
0 1 2 3
Genes
CU013548.1
BX324151.1
zgc:77784
Peaks
Links
score
0.10
0.05
0.00
19450000 19500000 19550000 19600000
chr15 position (bp)

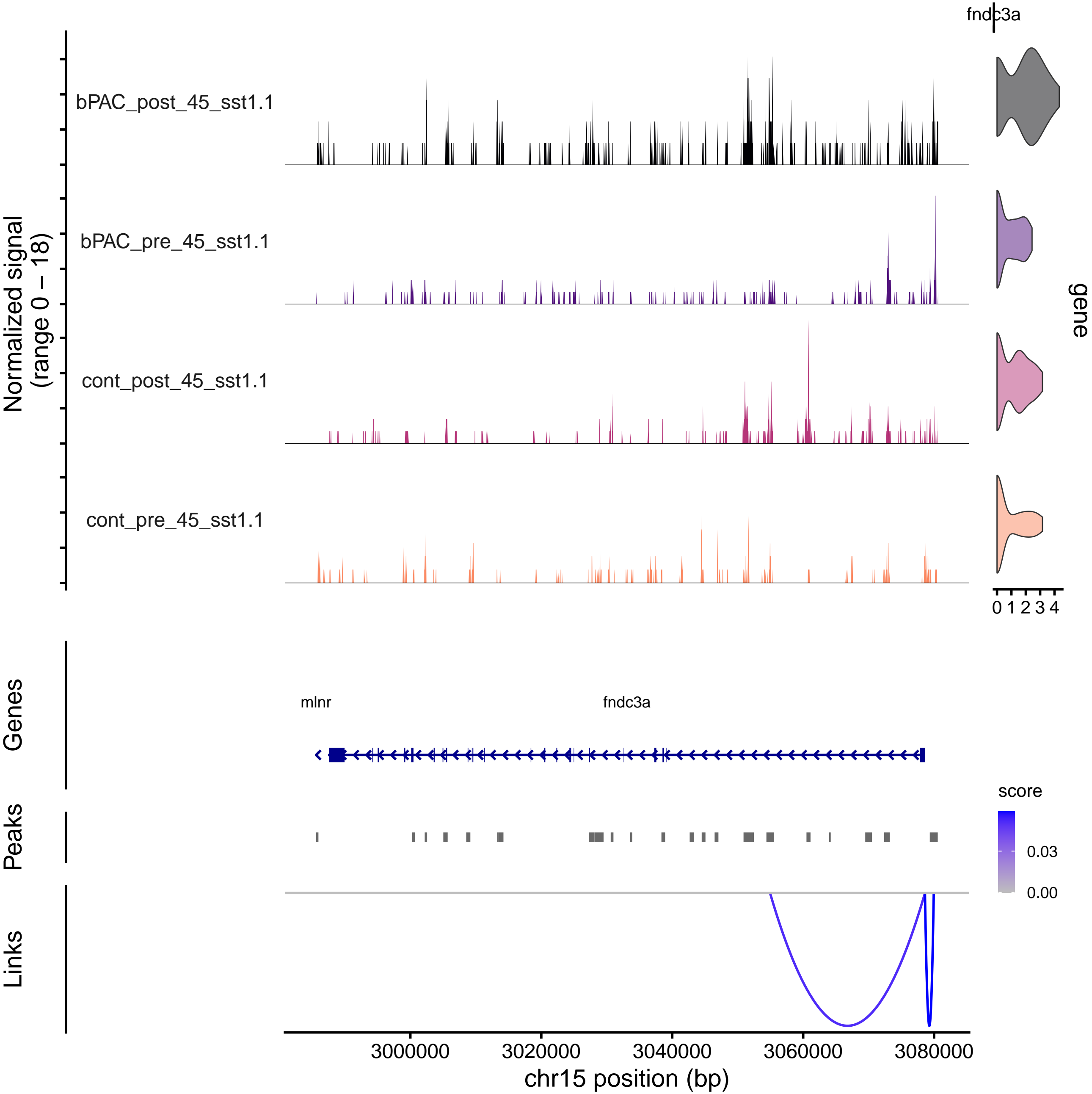


fndc3a
Normalized signal
(range 0 – 18)
bPAC_post_45_sst1.1
bPAC_pre_45_sst1.1
cont_post_45_sst1.1
cont_pre_45_sst1.1
gene
0 1 2 3 4
Genes
mlnr
fndc3a
Peaks
score
0.03
0.00
Links
3000000
3020000
3040000
3060000
3080000
chr15 position (bp)

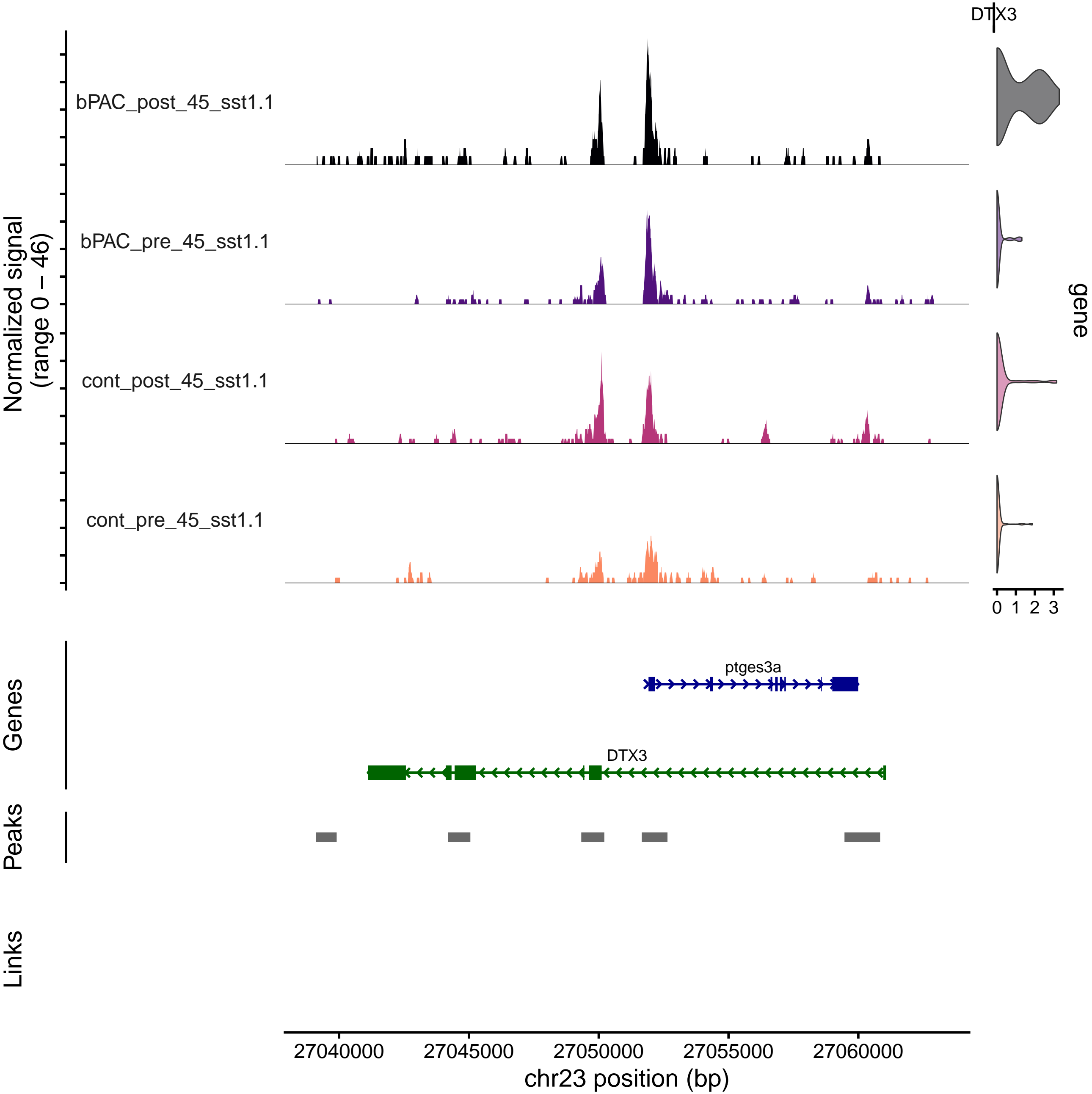

DTX3
Normalized signal
(range 0 – 46)
bPAC_post_45_sst1.1
bPAC_pre_45_sst1.1
cont_post_45_sst1.1
cont_pre_45_sst1.1
gene
0 1 2 3
Genes
ptges3a
DTX3
Peaks
Links
27040000 27045000 27050000 27055000 27060000
chr23 position (bp)

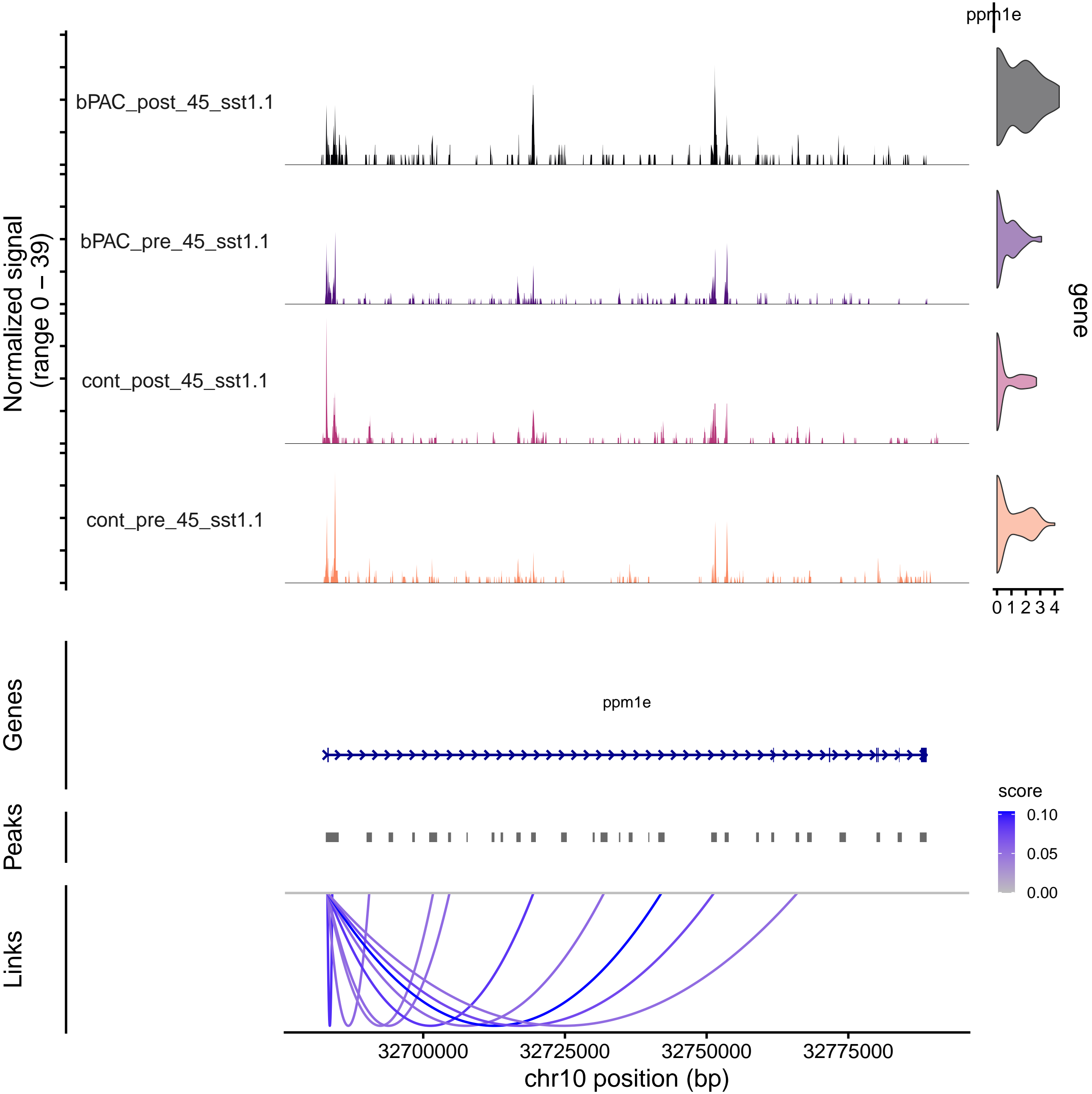

ppm1e
Normalized signal
(range 0 – 39)
bPAC_post_45_sst1.1
bPAC_pre_45_sst1.1
cont_post_45_sst1.1
cont_pre_45_sst1.1
gene
0 1 2 3 4
Genes
ppm1e
Peaks
score
0.10
0.05
0.00
Links
32700000
32725000
32750000
32775000
chr10 position (bp)

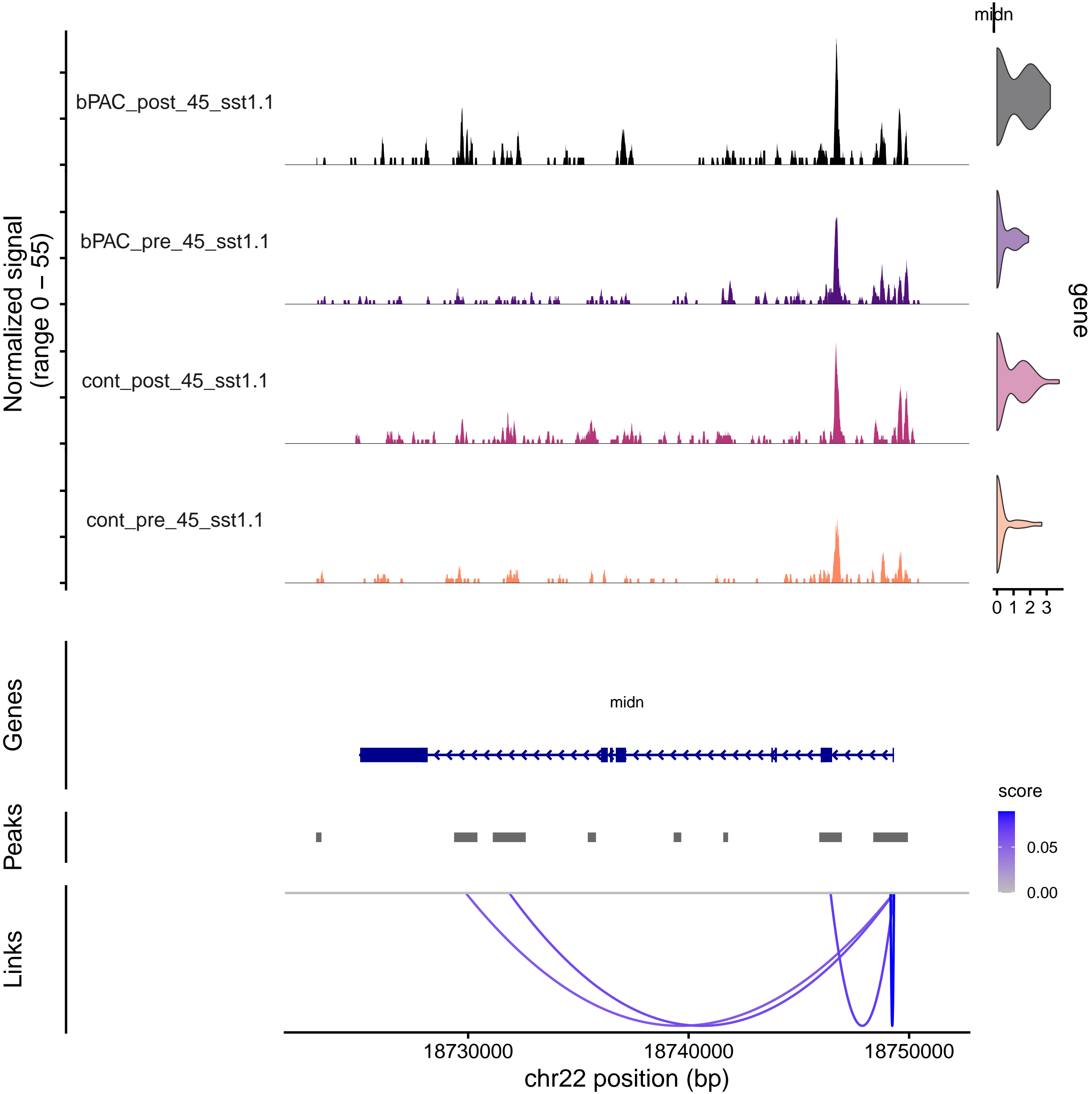

midn
Normalized signal
(range 0 – 55)
bPAC_post_45_sst1.1
bPAC_pre_45_sst1.1
cont_post_45_sst1.1
cont_pre_45_sst1.1
gene
0 1 2 3
Genes
midn
Peaks
Links
score
0.05
0.00
18730000
18740000
18750000
chr22 position (bp)

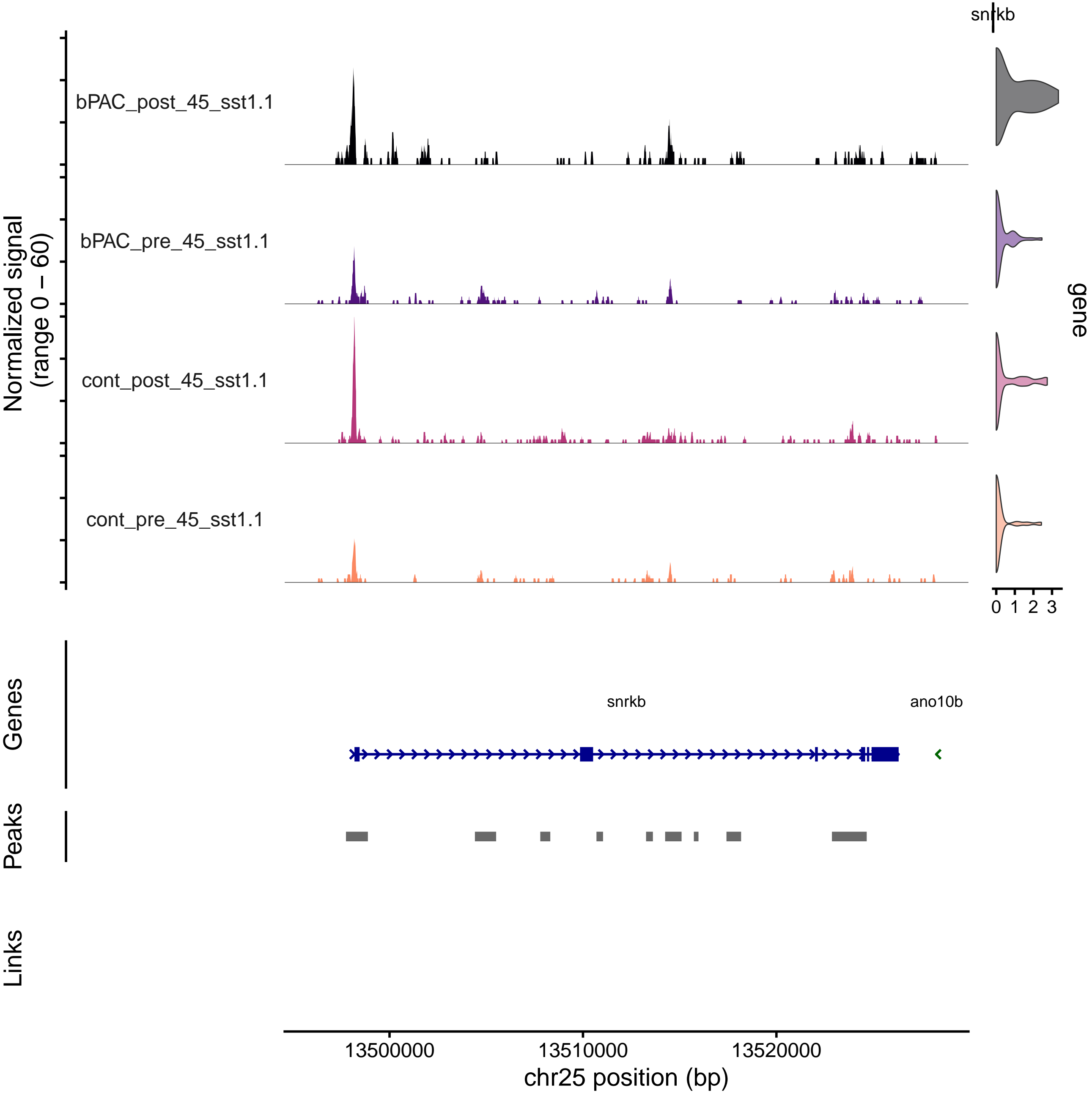

snrkb
Normalized signal
(range 0 – 60)
bPAC_post_45_sst1.1
bPAC_pre_45_sst1.1
cont_post_45_sst1.1
cont_pre_45_sst1.1
gene
0 1 2 3
Genes
snrkb
ano10b
Peaks
Links
13500000
13510000
13520000
chr25 position (bp)
