## Supplementary material for "Developmental glucocorticoid excess latently sensitises preoptic neuroendocrine subpopulations to acute stress in adulthood": Supplementary_Data_6_swimming_traces.pdf

Swimming traces of individual fish (behavioural experiments)

Choi et al. Developmental glucocorticoid excess latently sensitises preoptic neuroendocrine

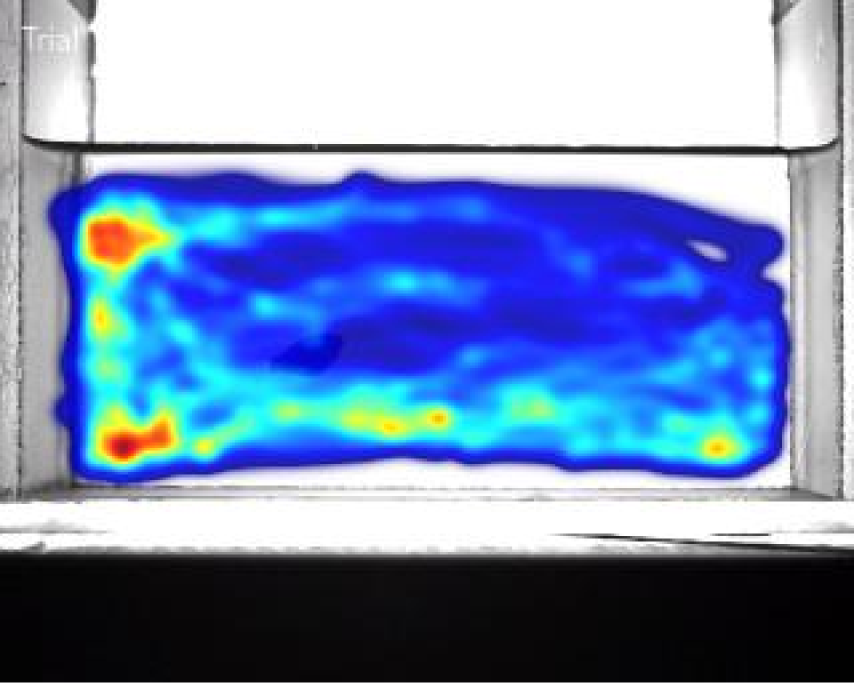


Trial 1

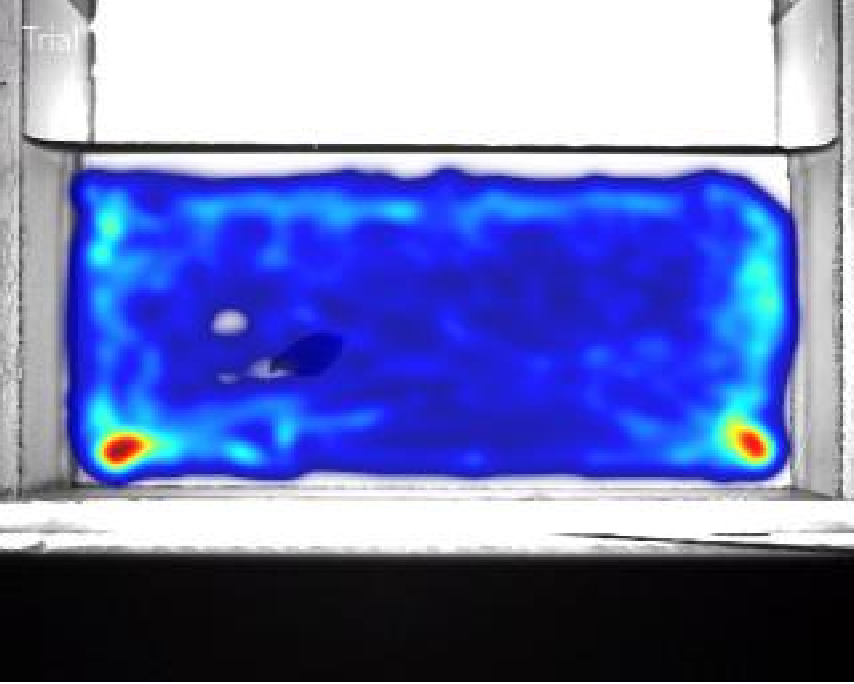



Trial 2

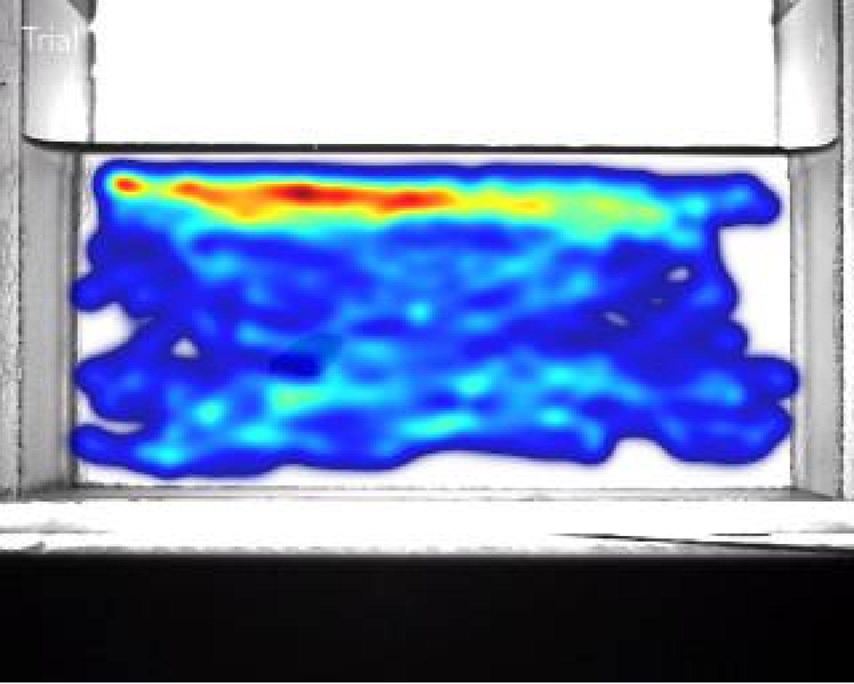


Trial 3

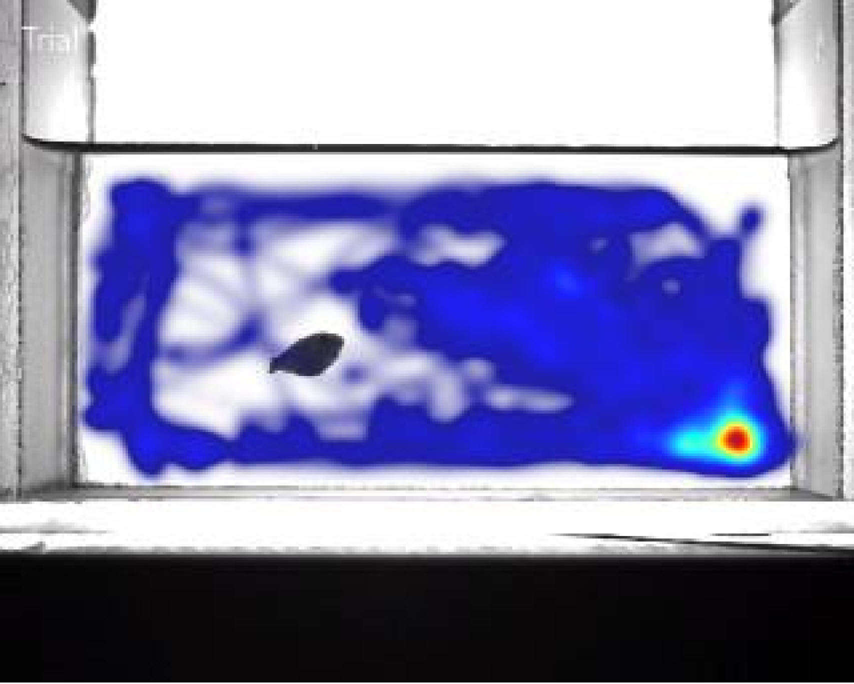


Trial 4

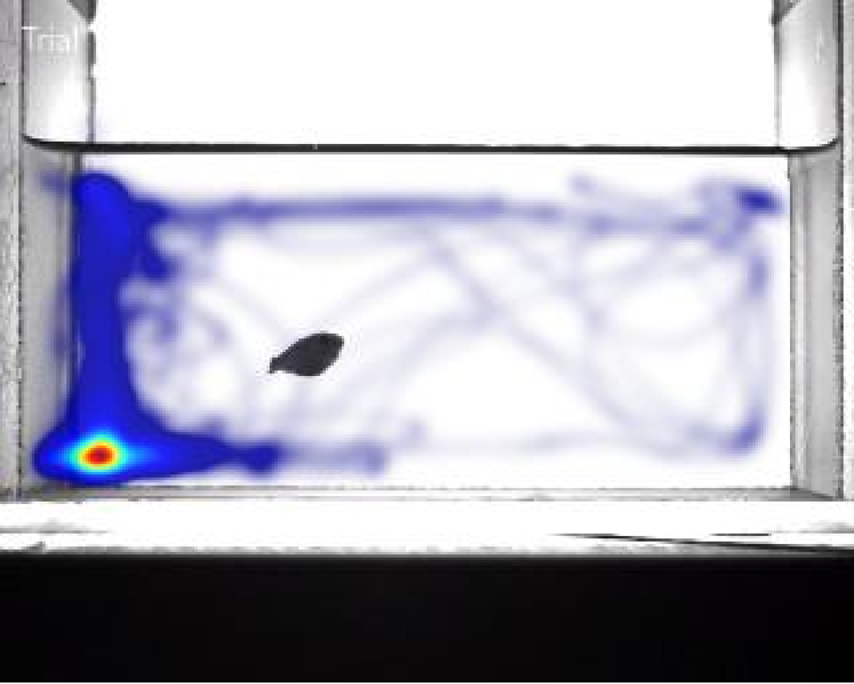



Trial 5

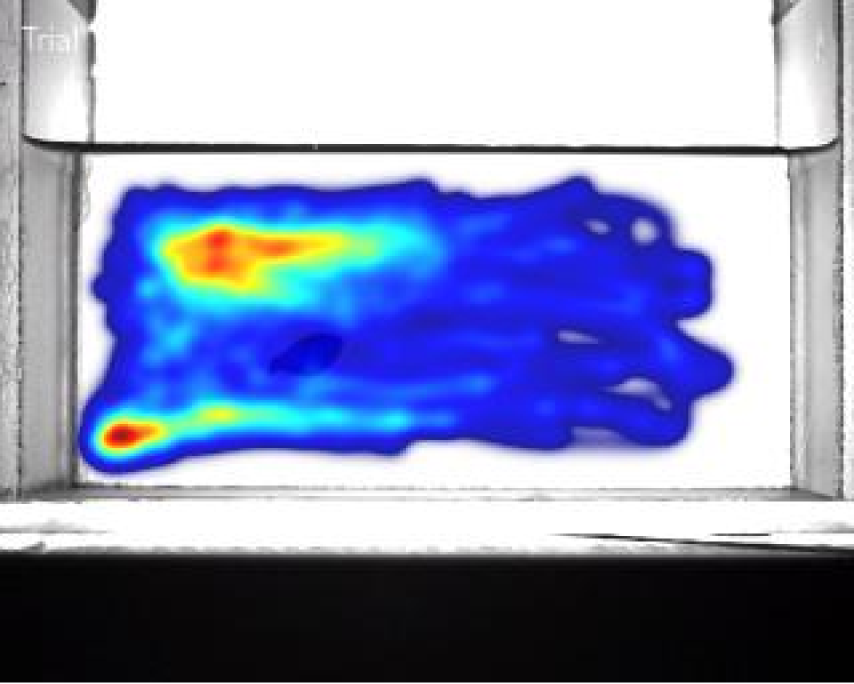



Trial 6

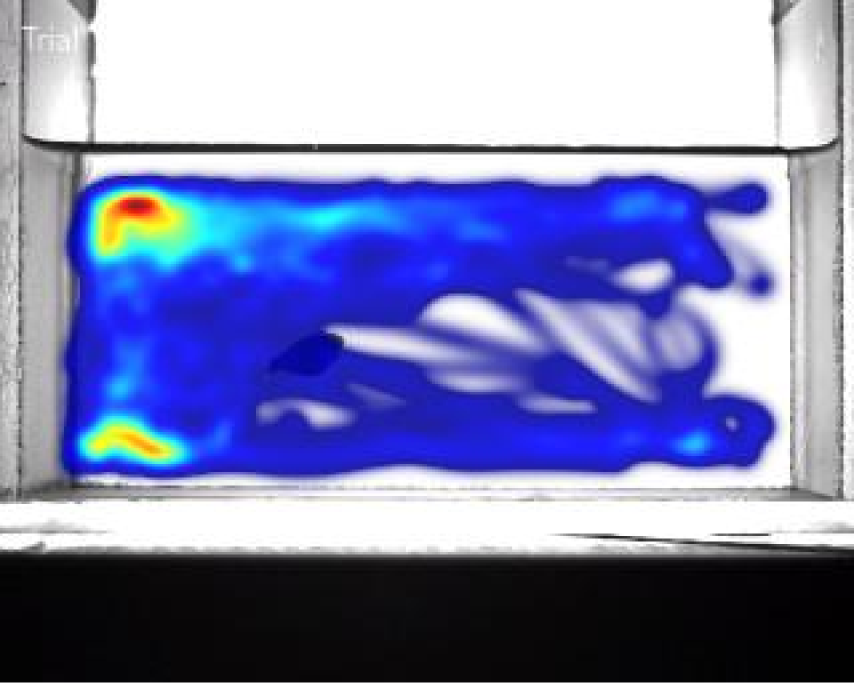


Trial 7

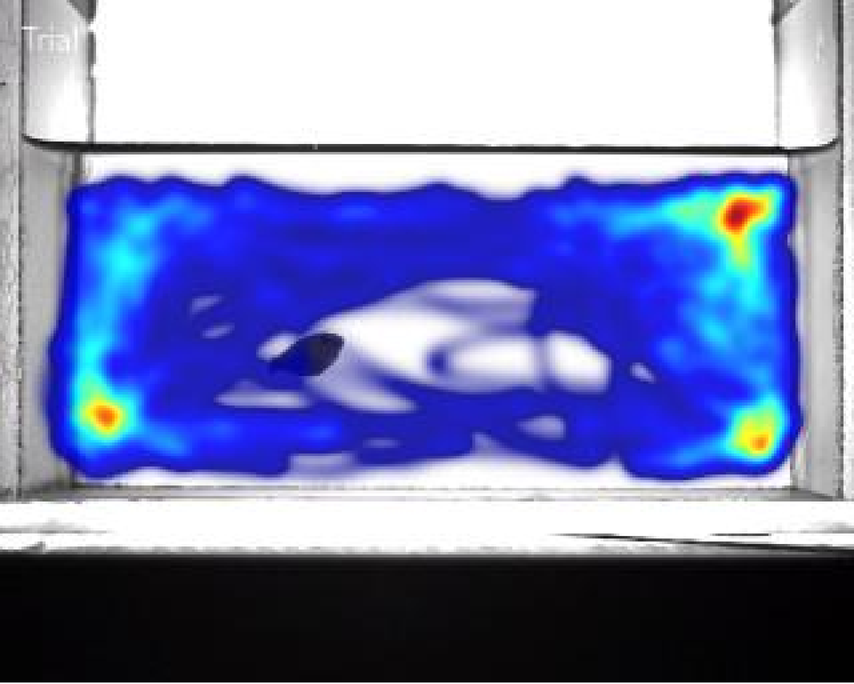


Trial 8

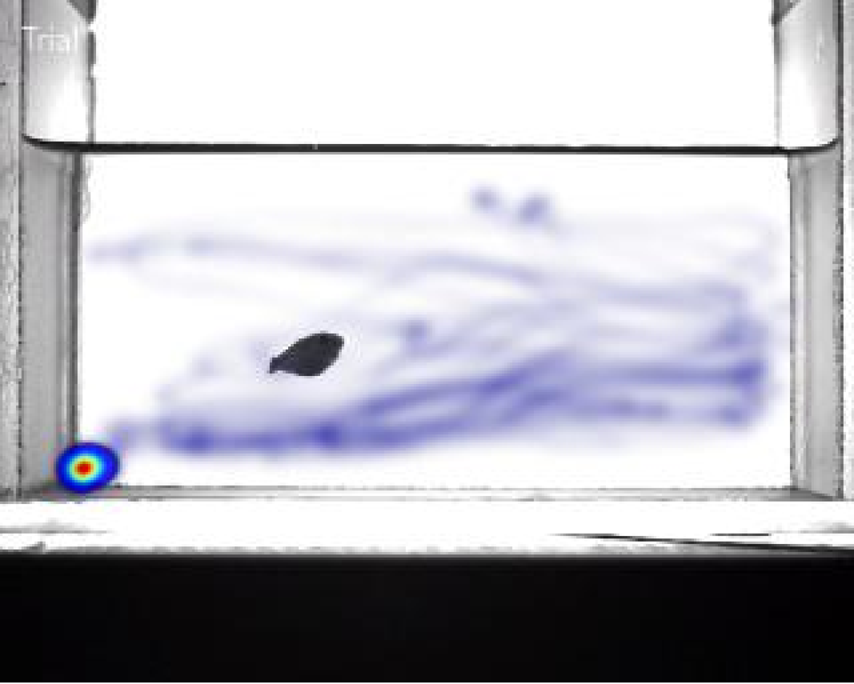



Trial 9

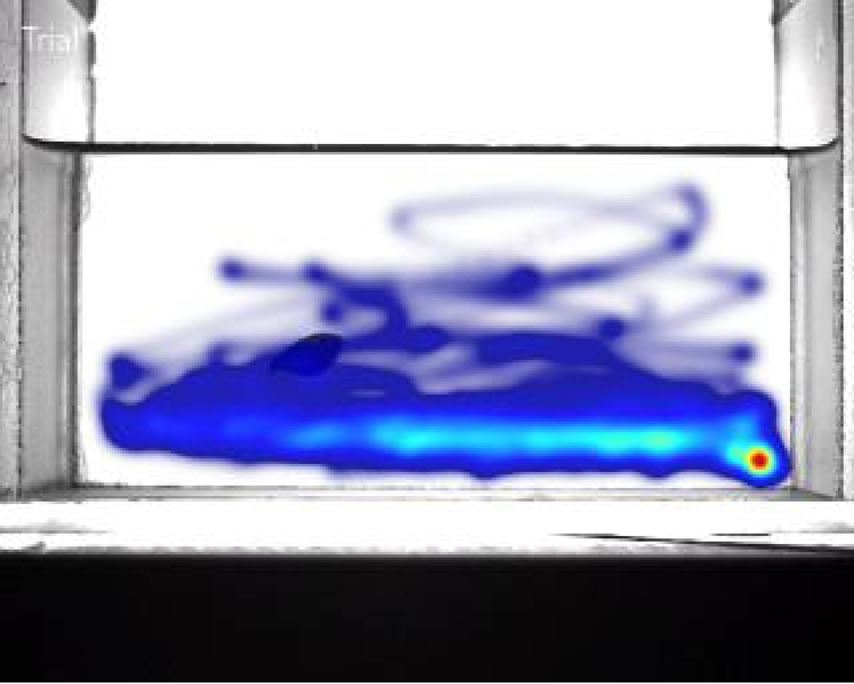


Trial 10

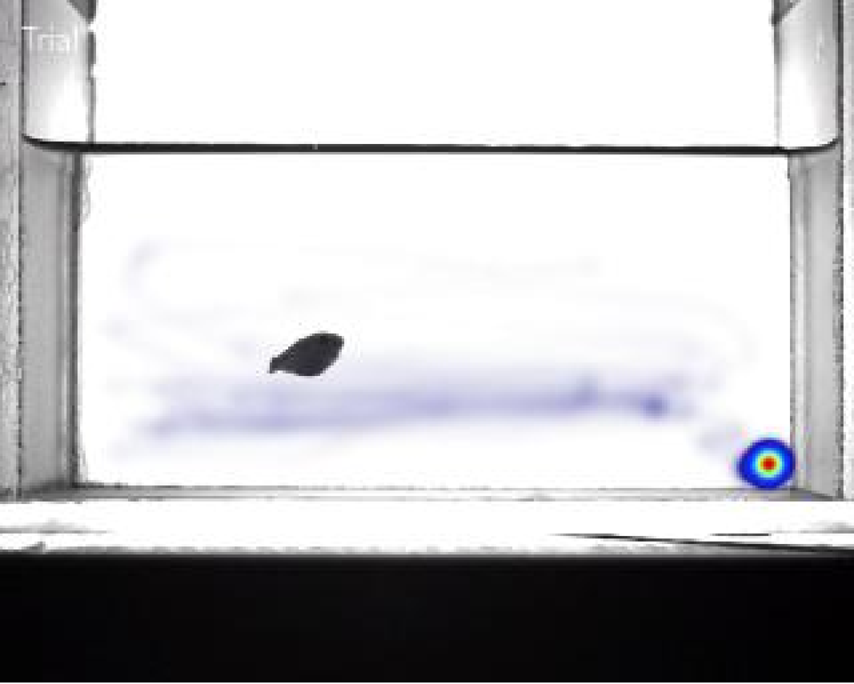


Trial 11

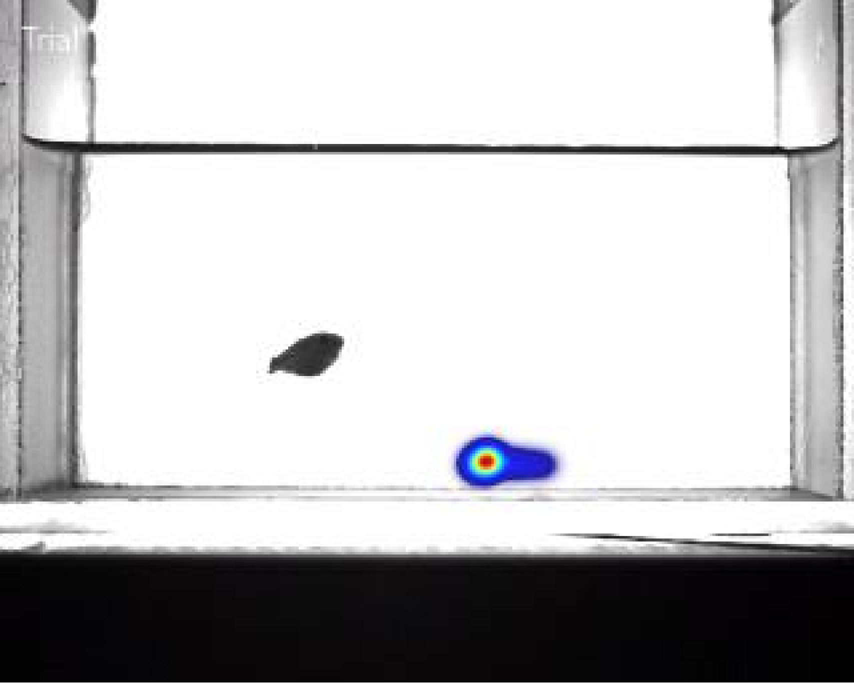


Trial 12

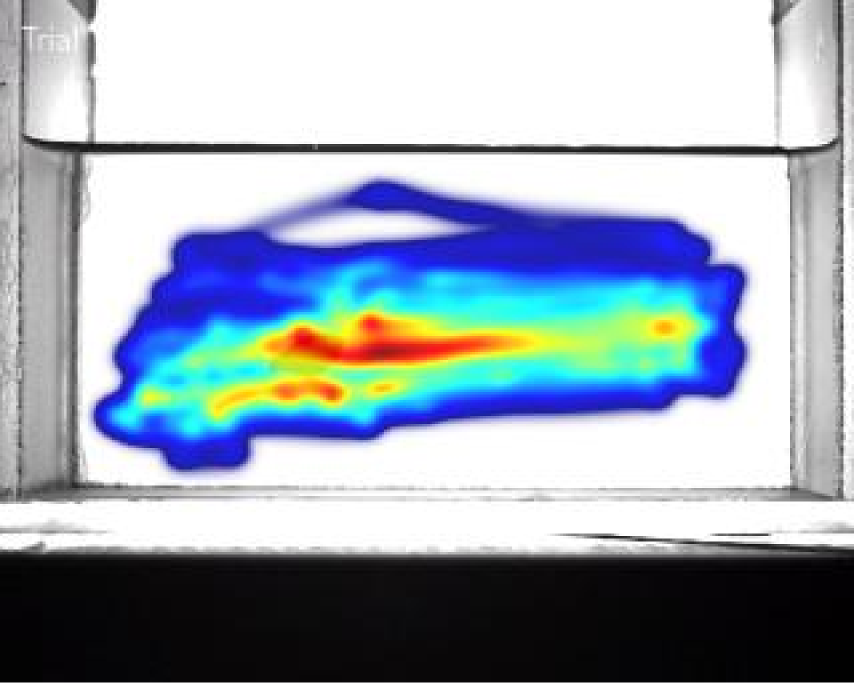


Trial 13

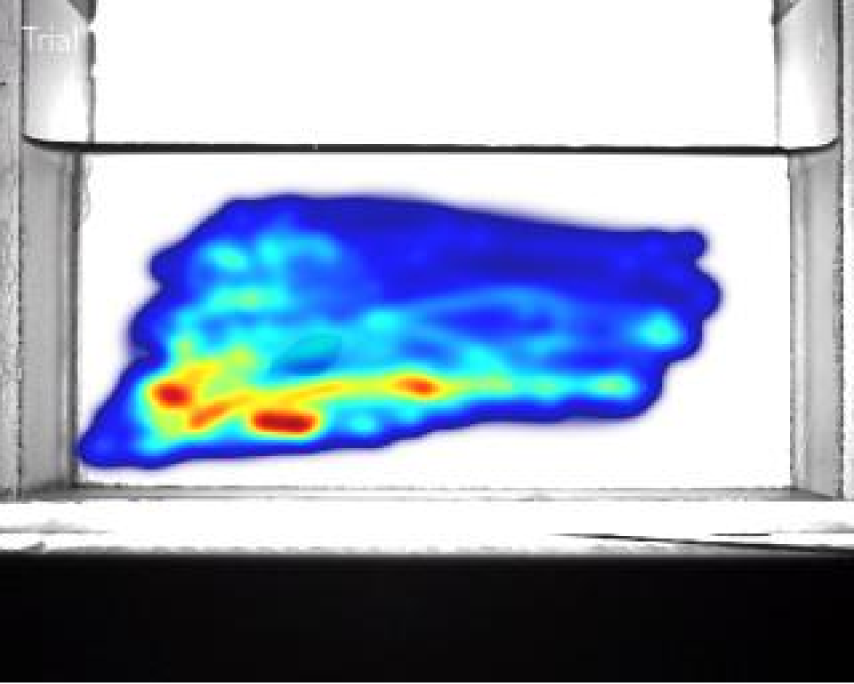


Trial 14

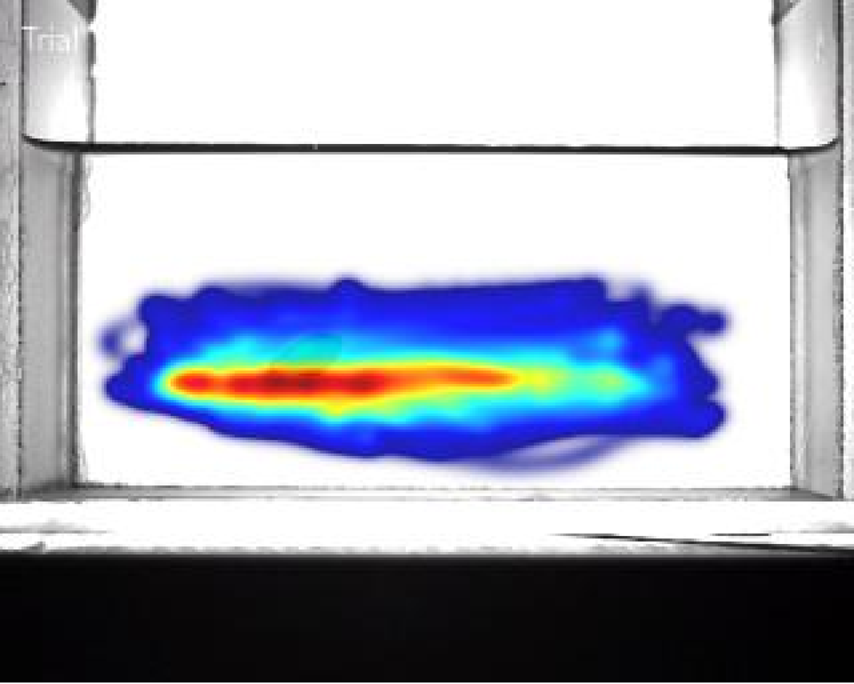


Trial 15

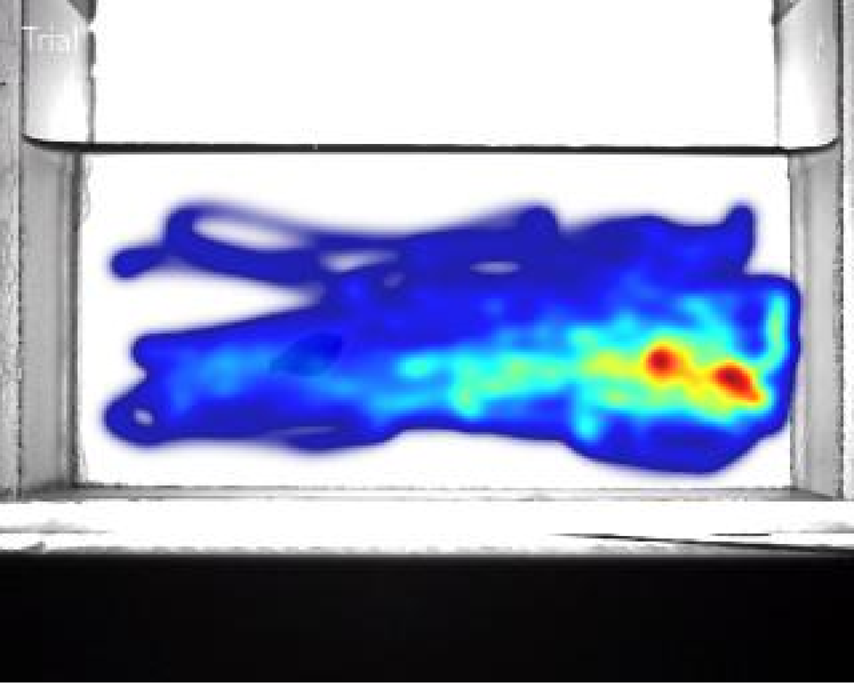



Trial 16

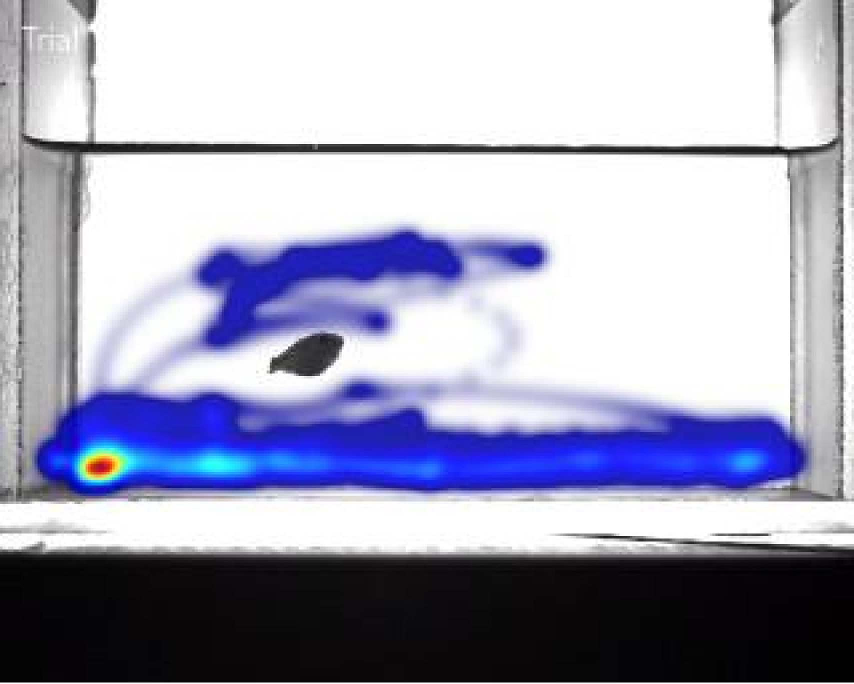


Trial 17

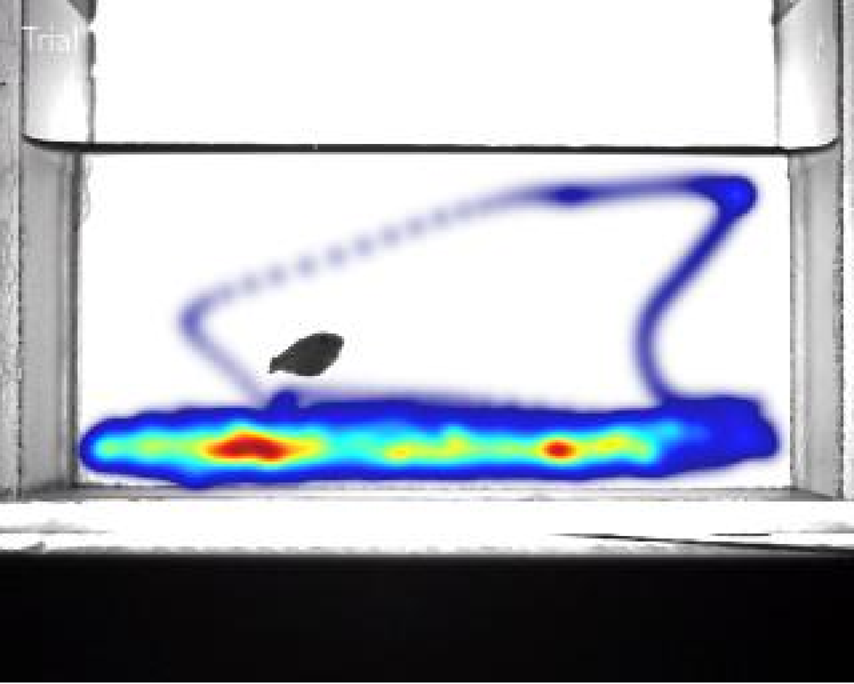


Trial 18

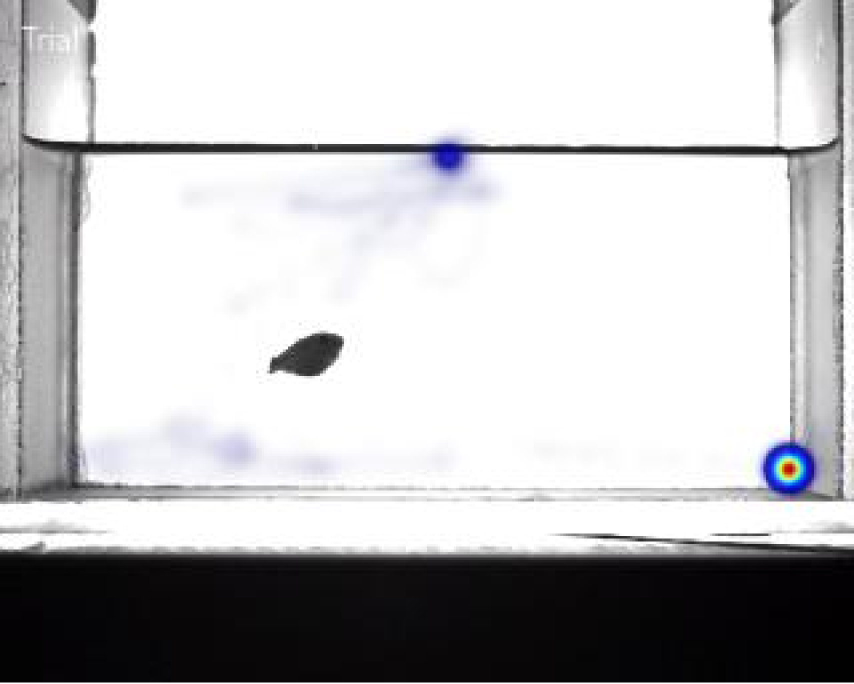


Trial 19

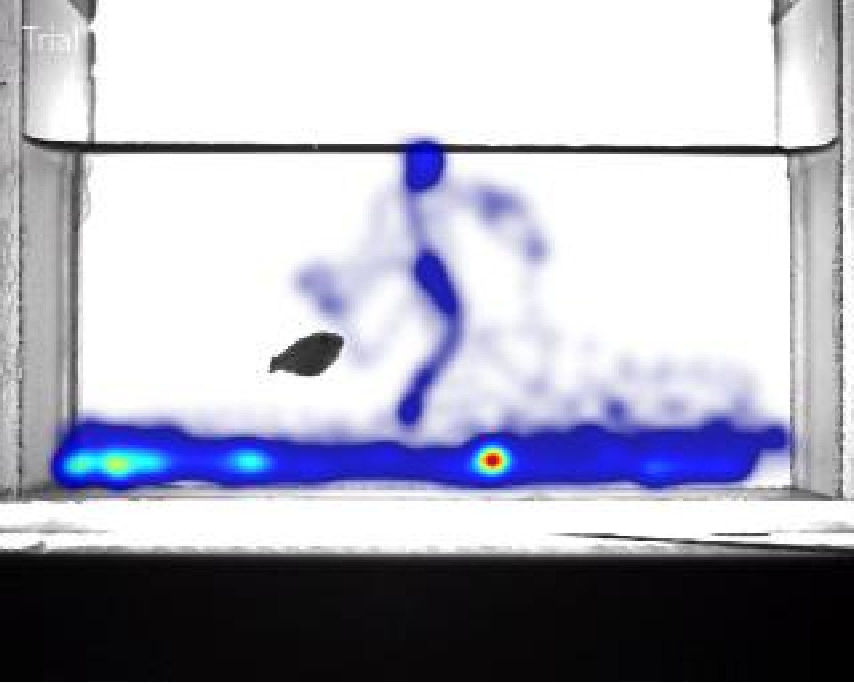


Trial 20

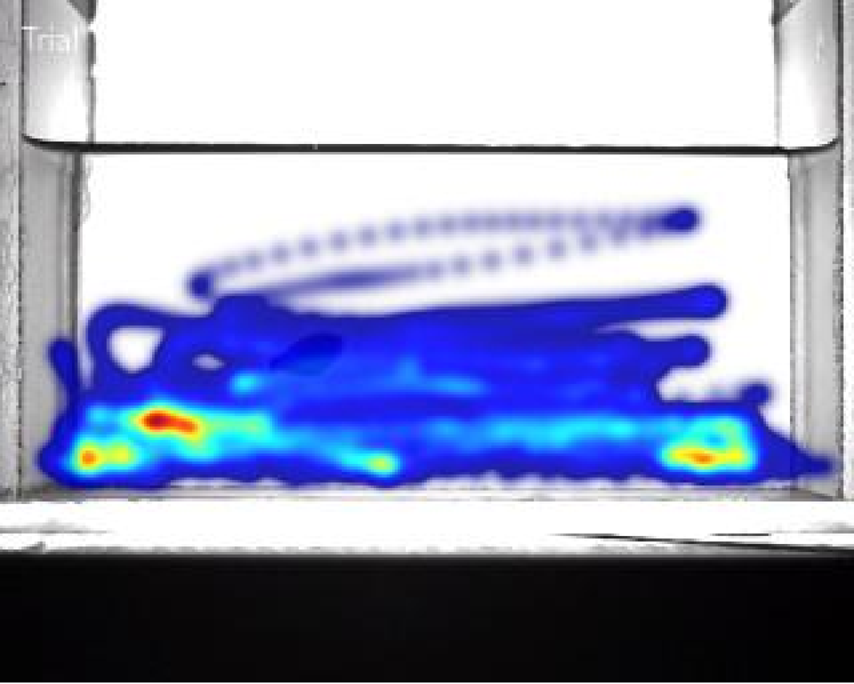


Trial 21

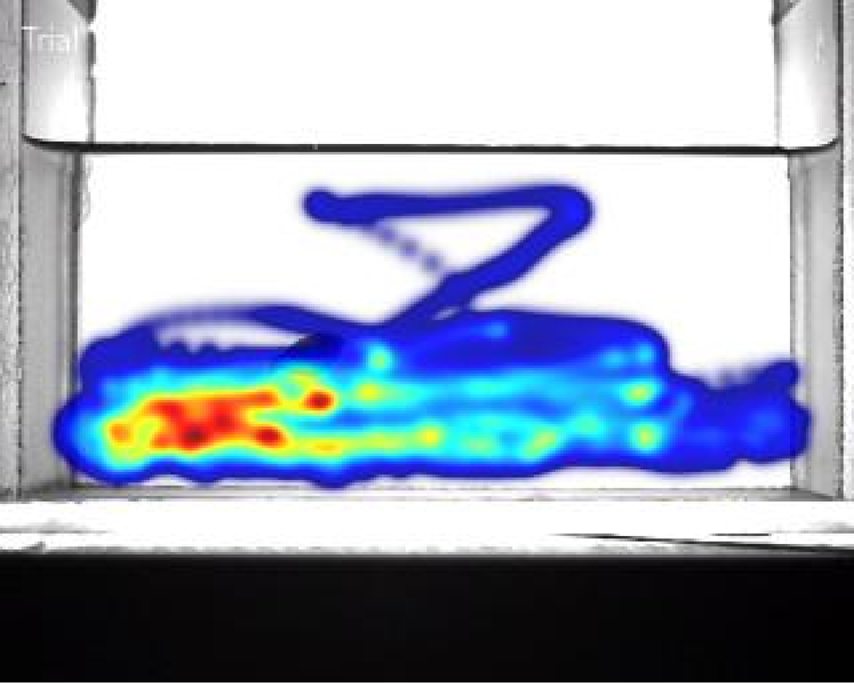


Trial 22

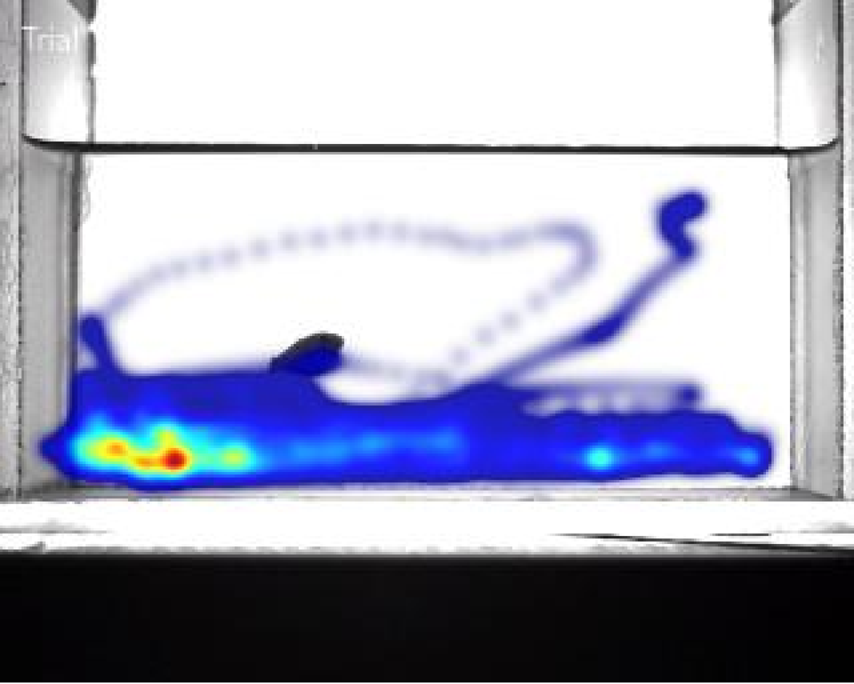


Trial 23

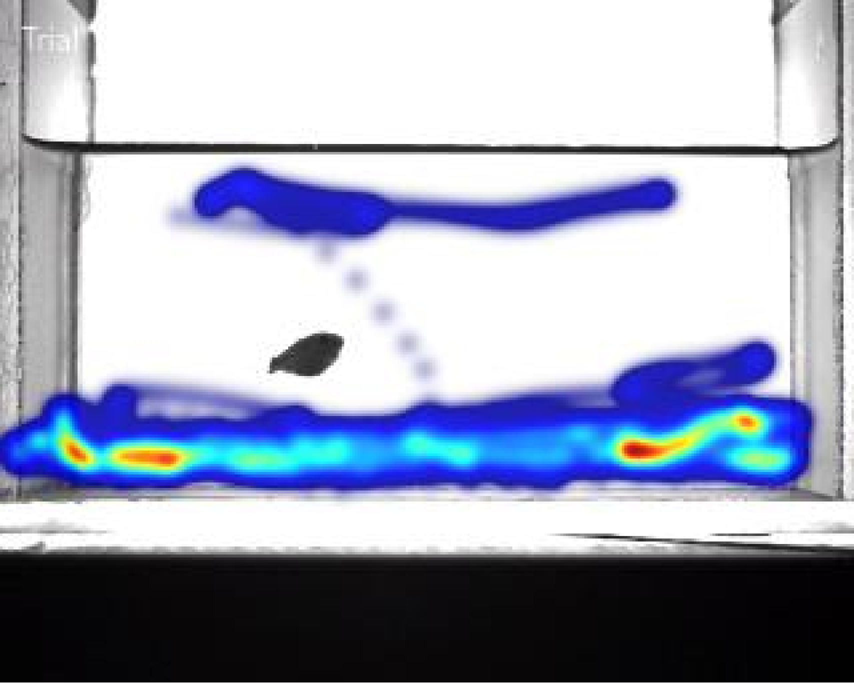



Trial 24

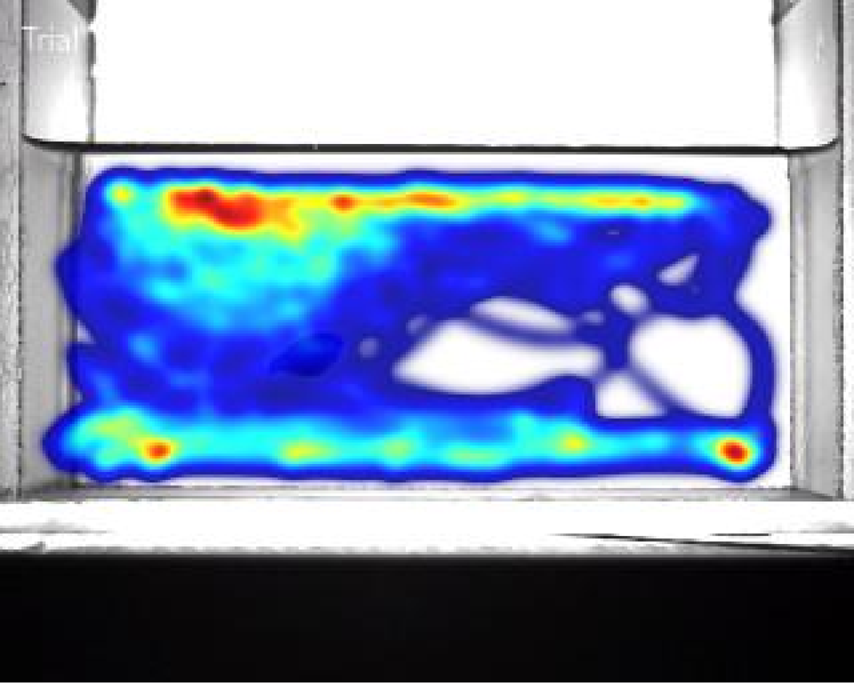


Trial 25

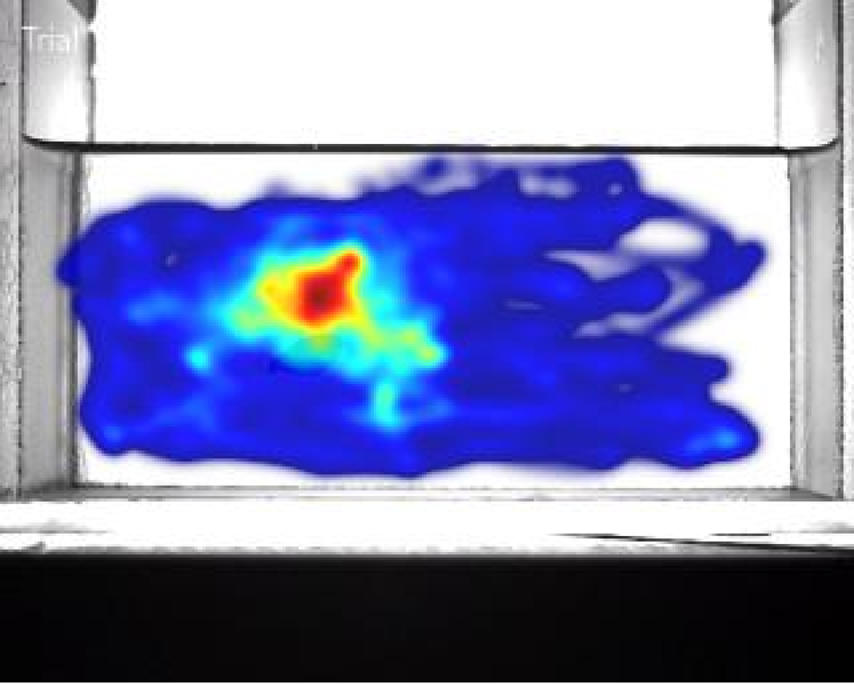


Trial 26

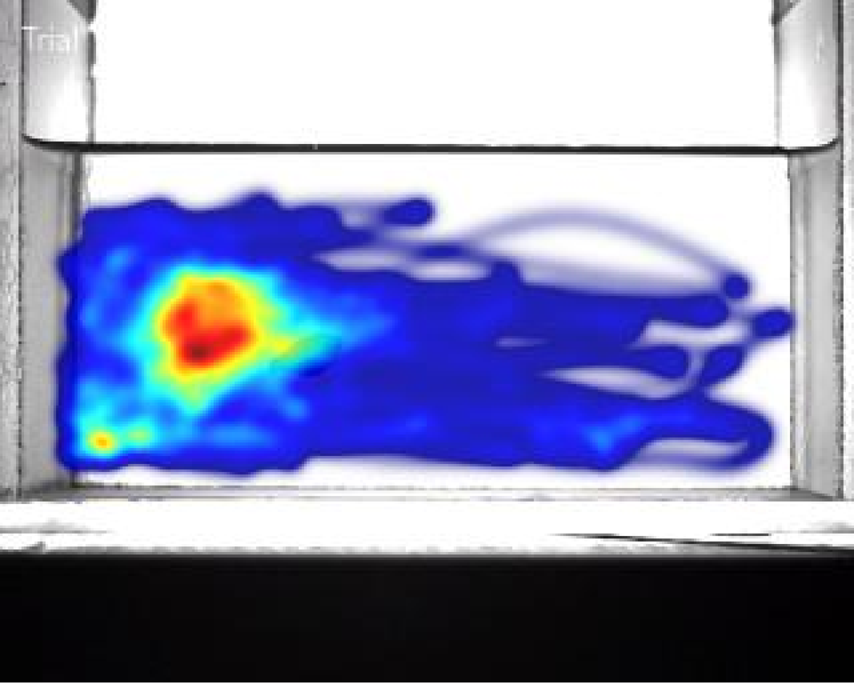


Trial 27

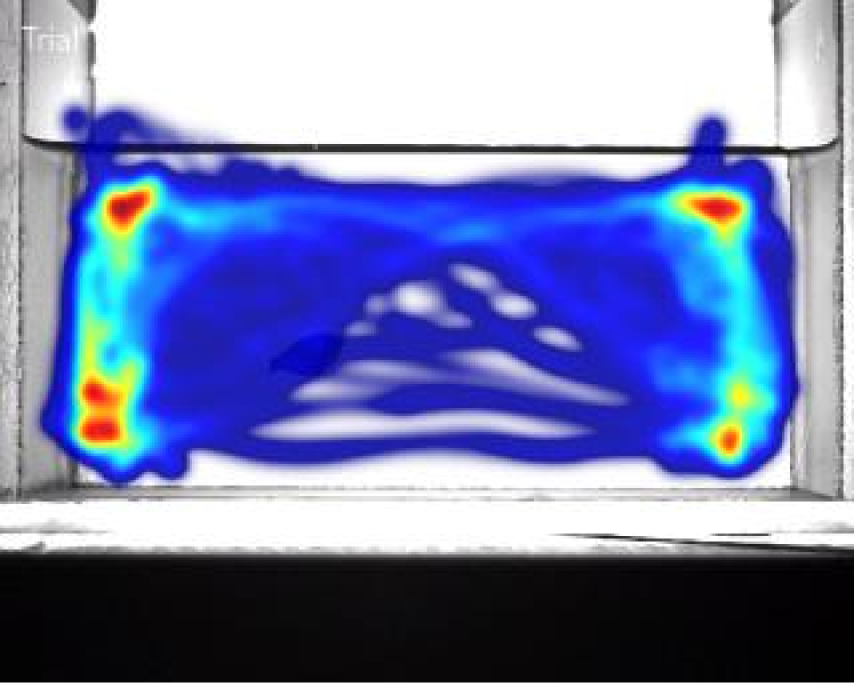


Trial 28

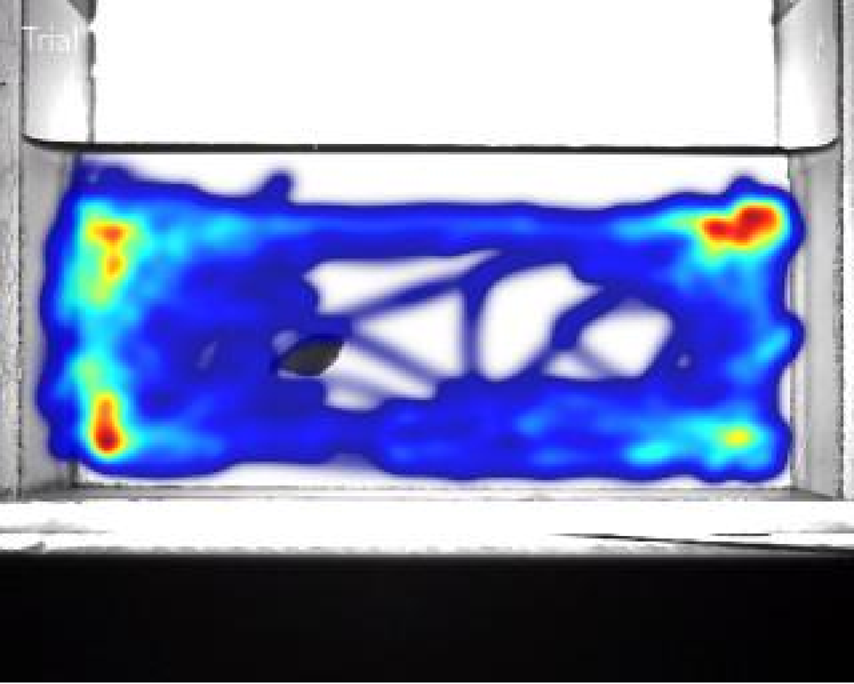


Trial 29

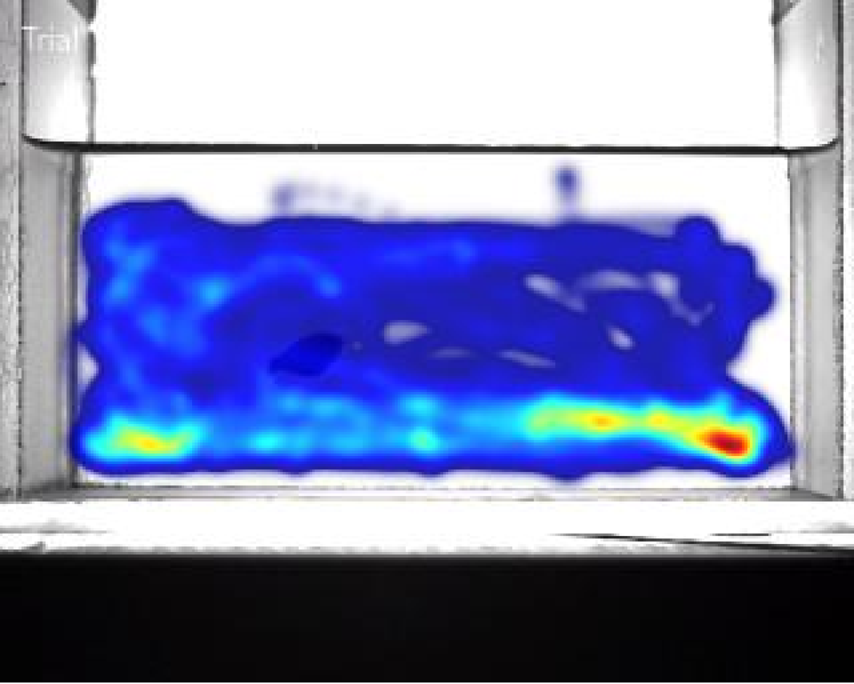


Trial 30

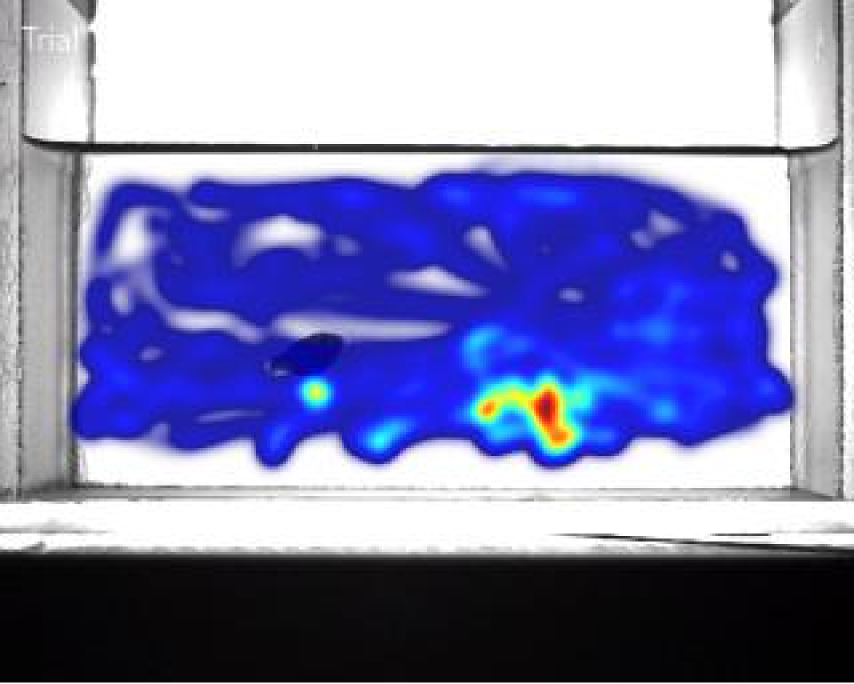


Trial 31

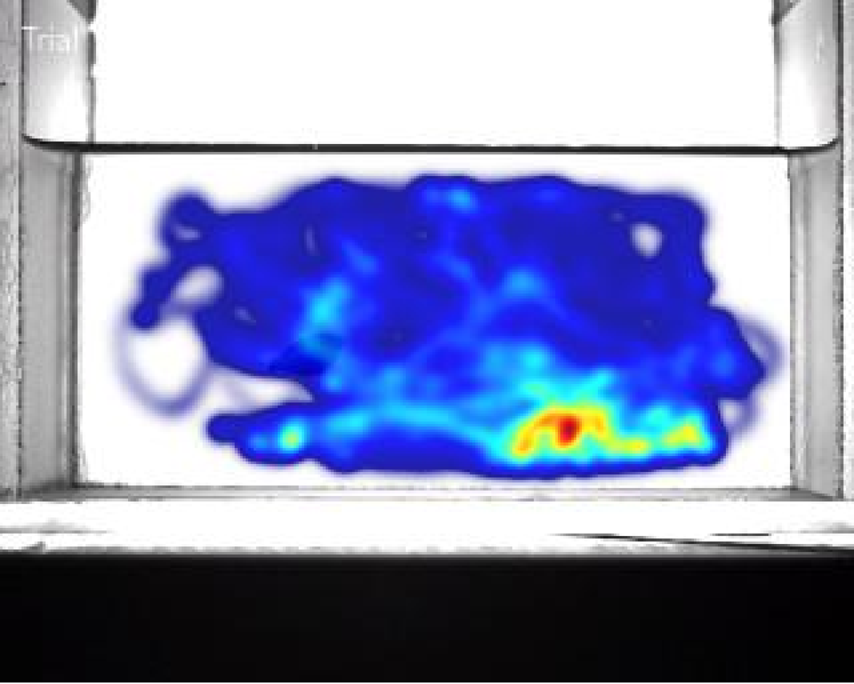


Trial 32

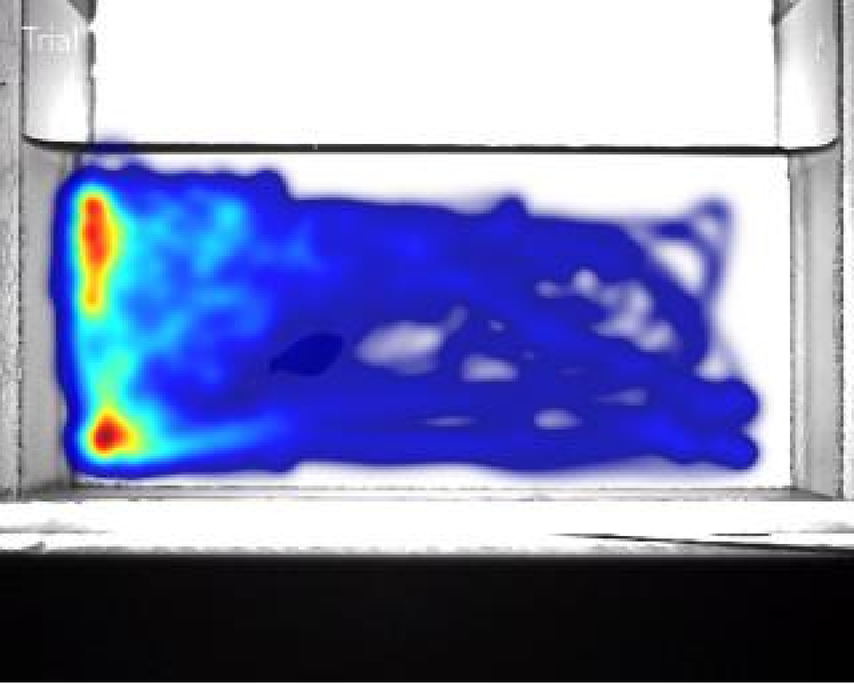


Trial 33

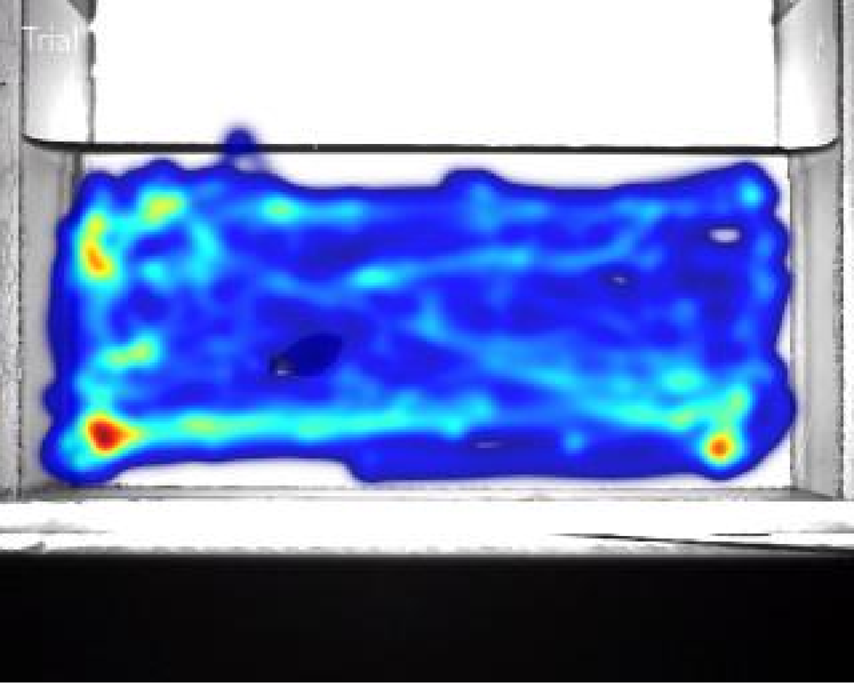


Trial 34

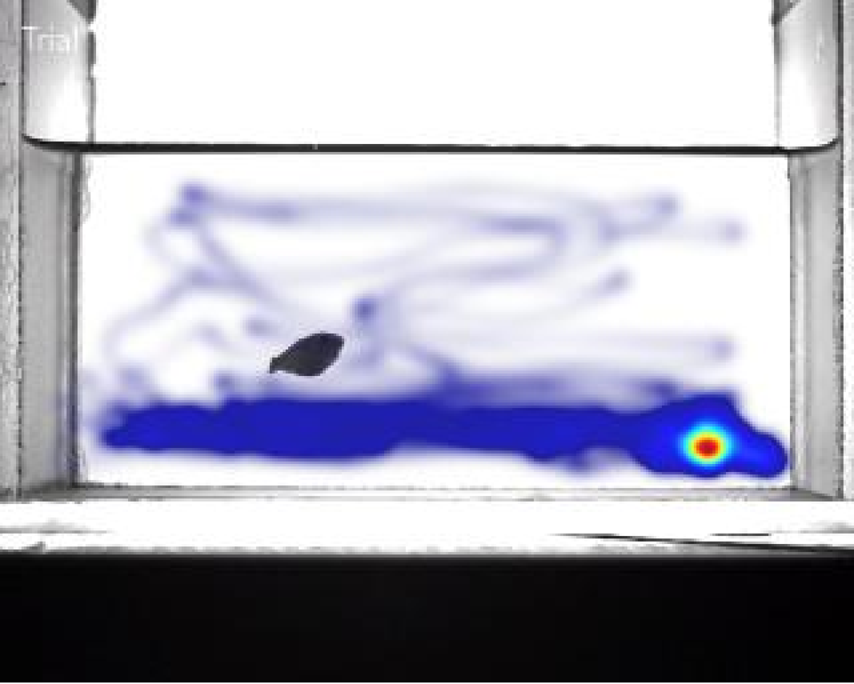


Trial 35

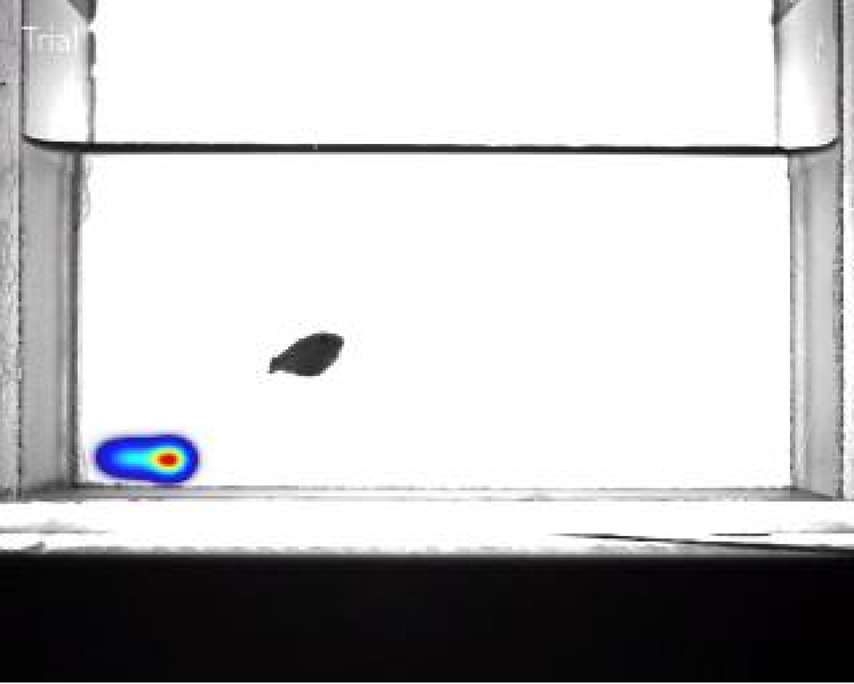


Trial 36

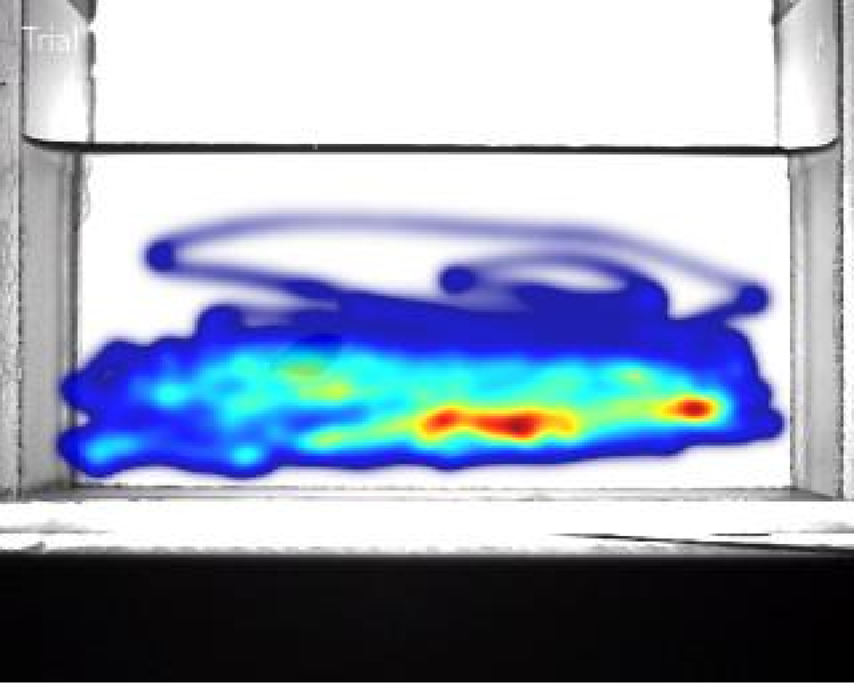


Trial 37

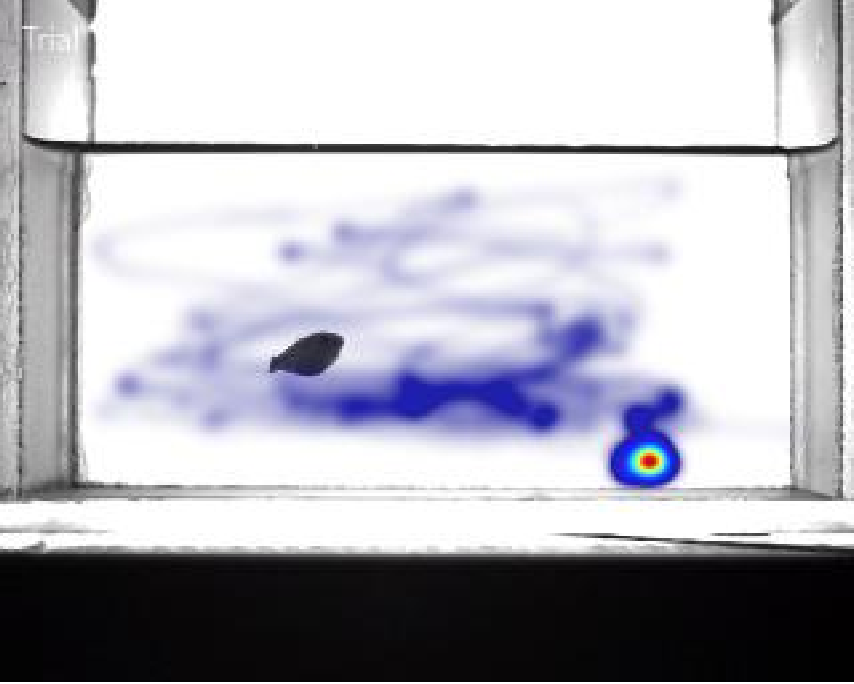


Trial 38

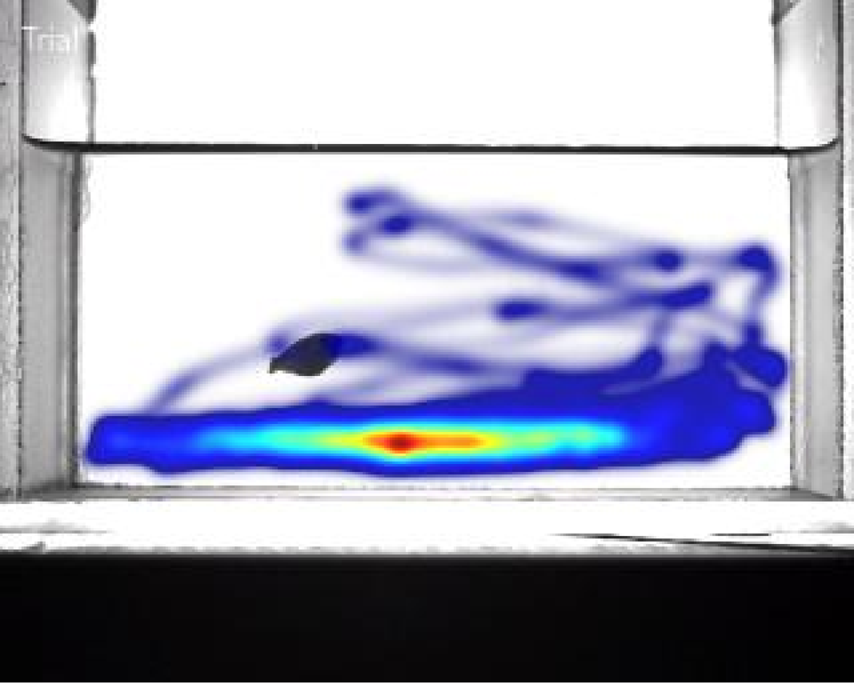


Trial 39

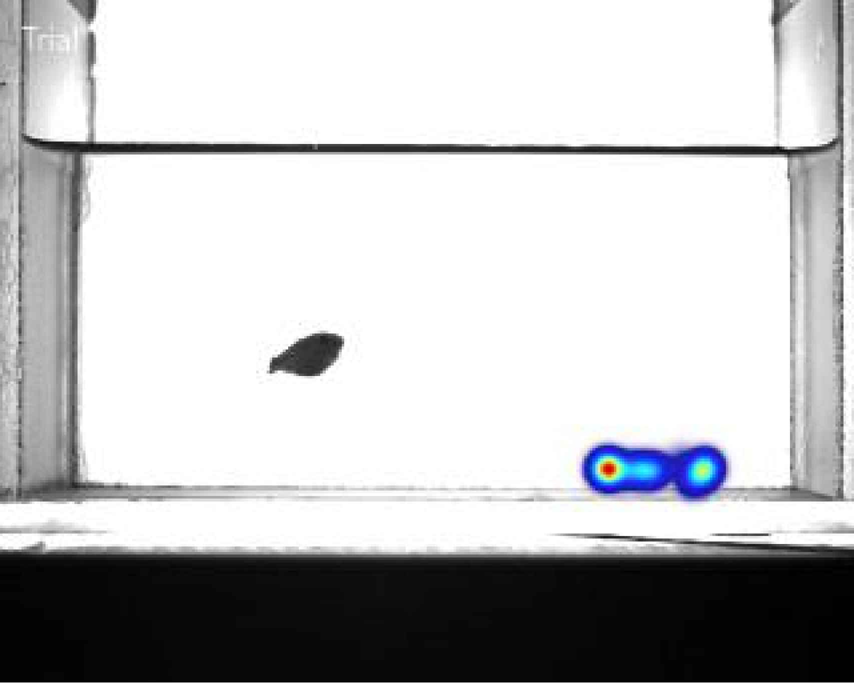


Trial 40

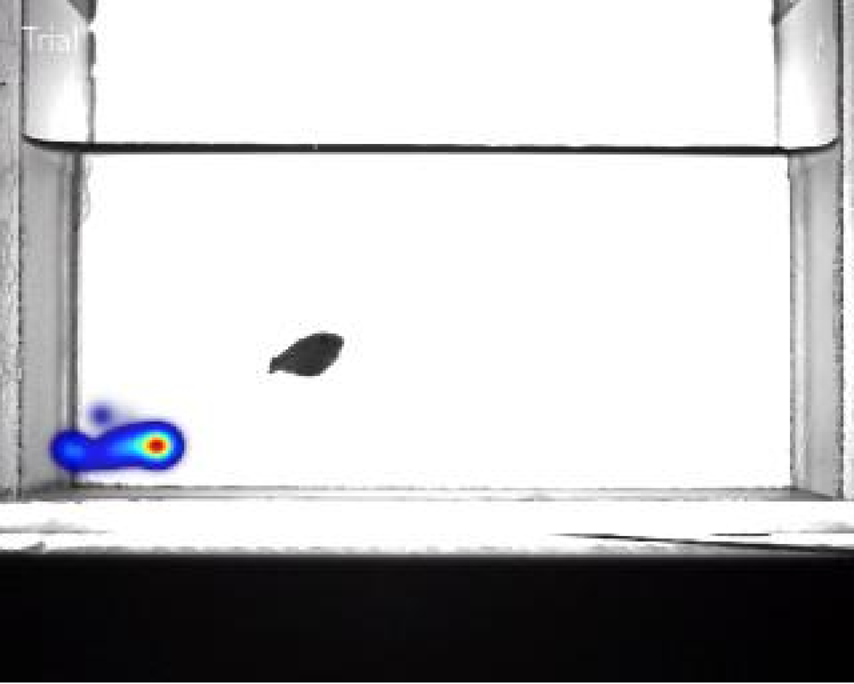


Trial 41

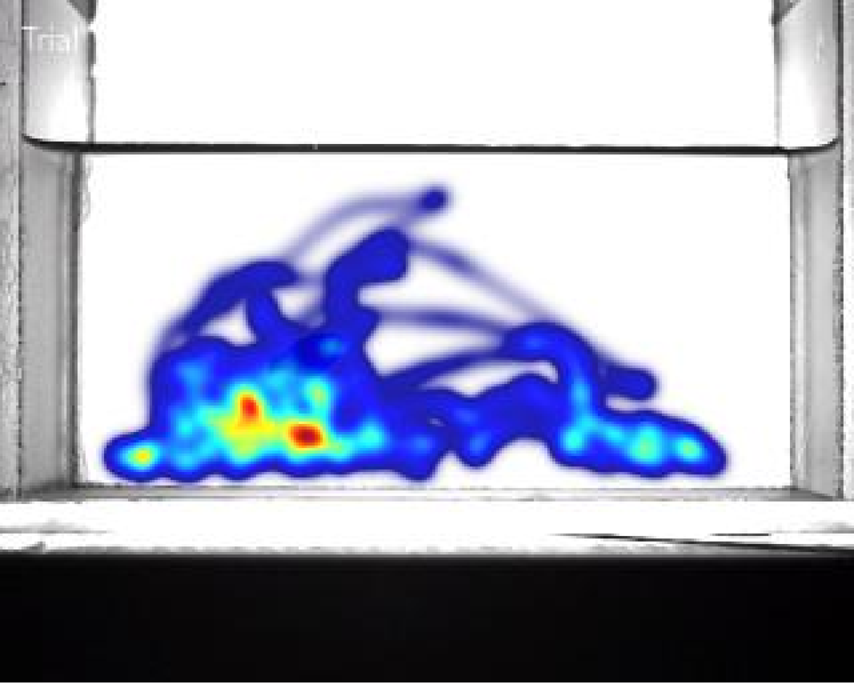



Trial 42

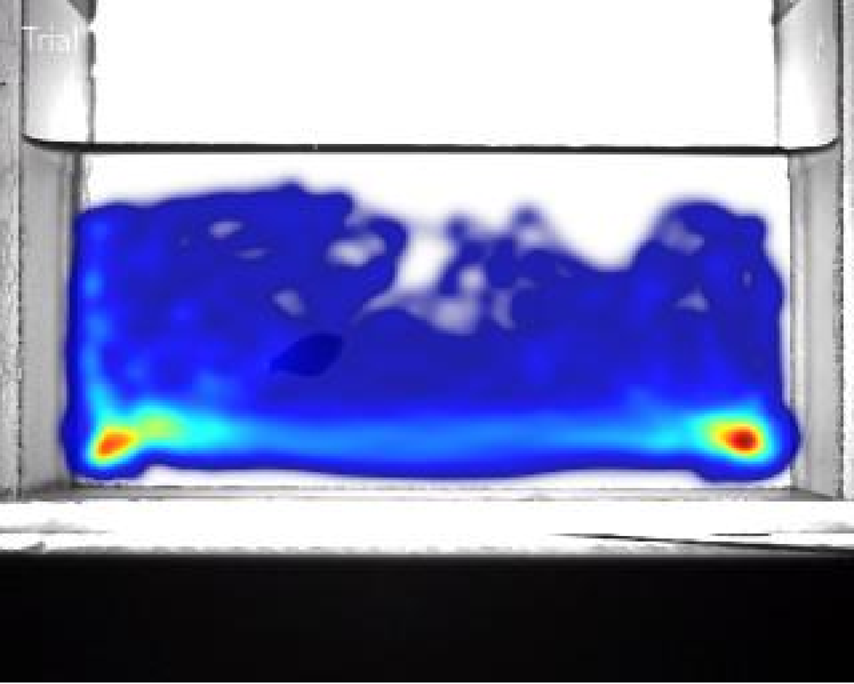


Trial 43

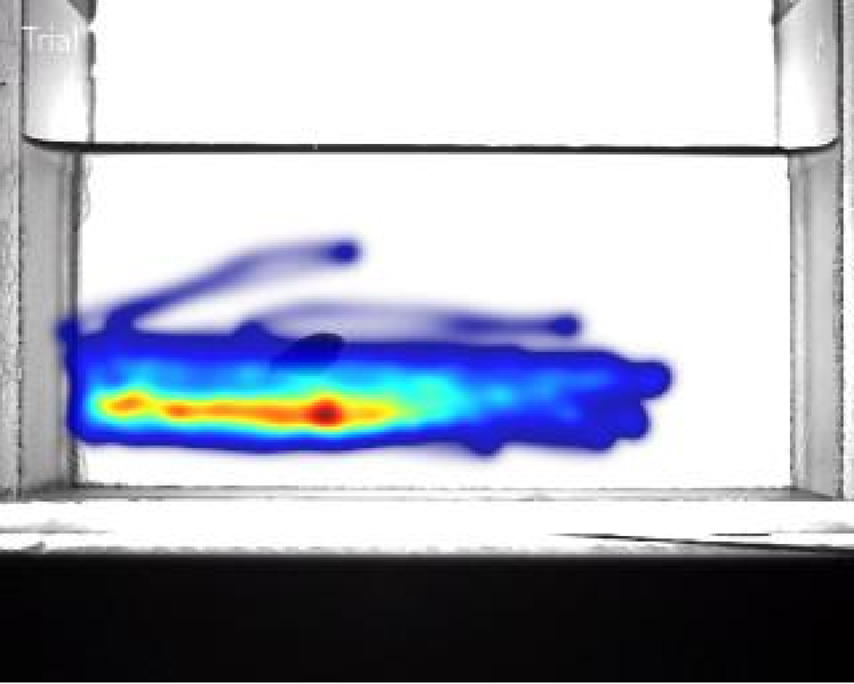


Trial 44

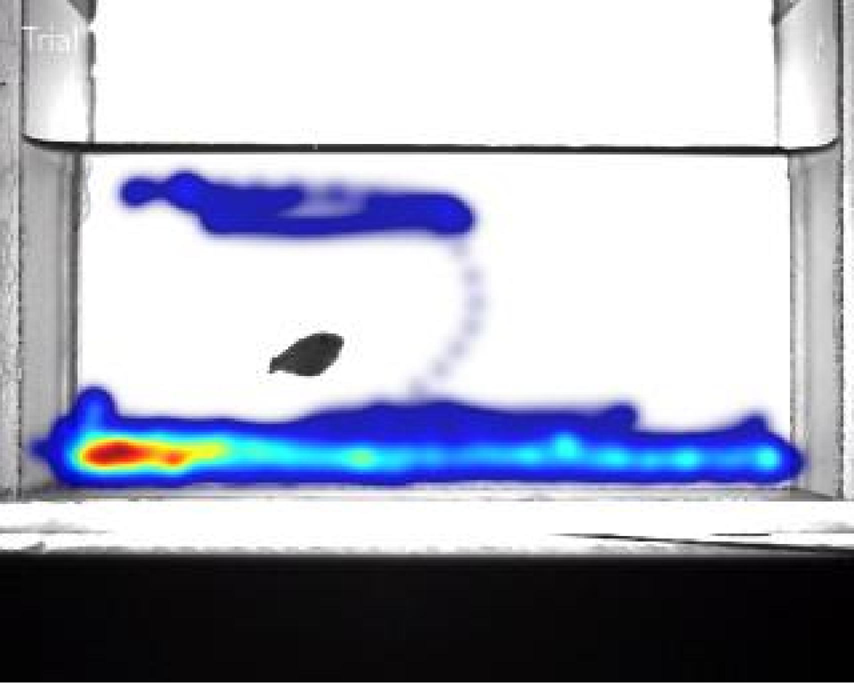


Trial 45

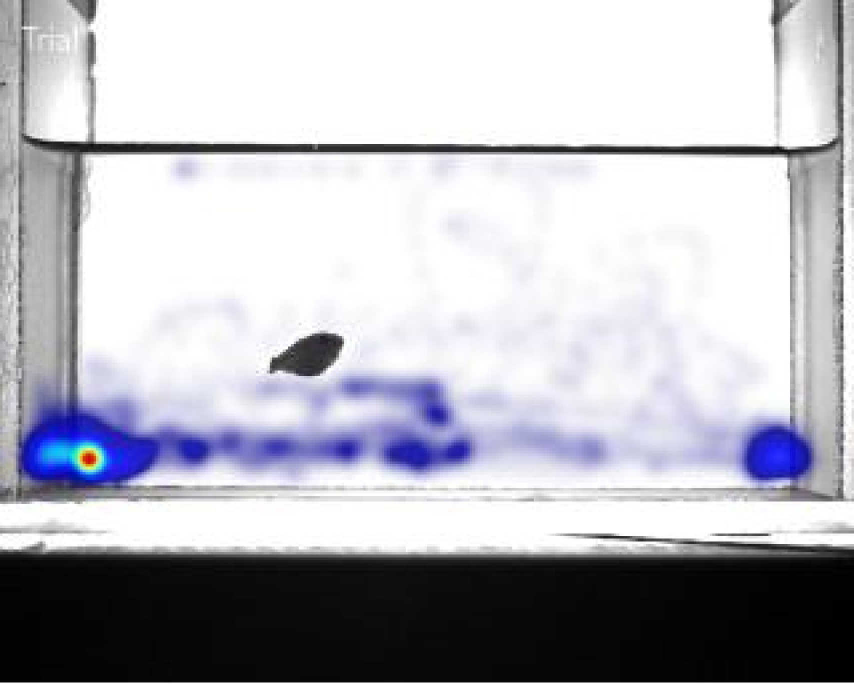


Trial 46

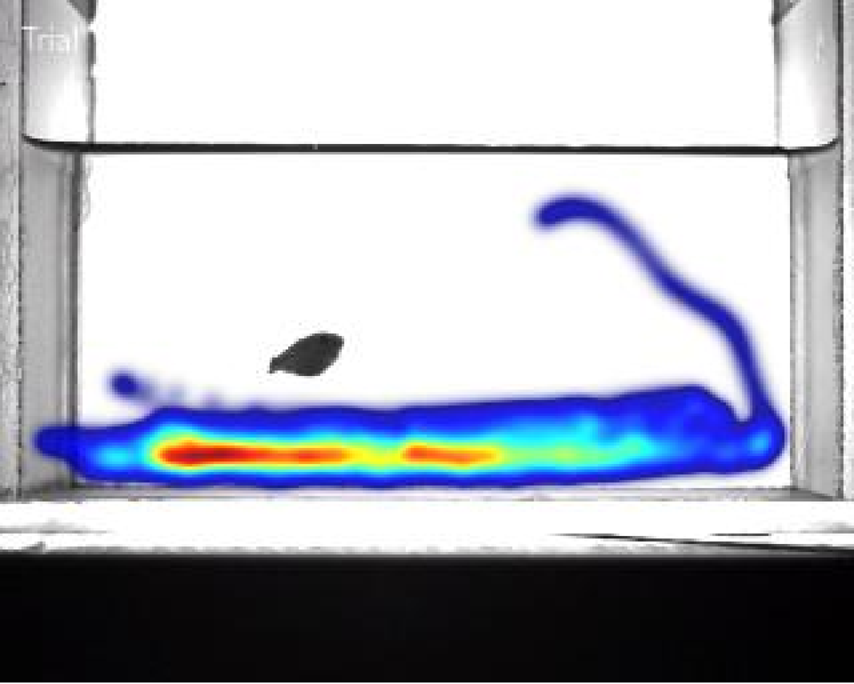


Trial 47

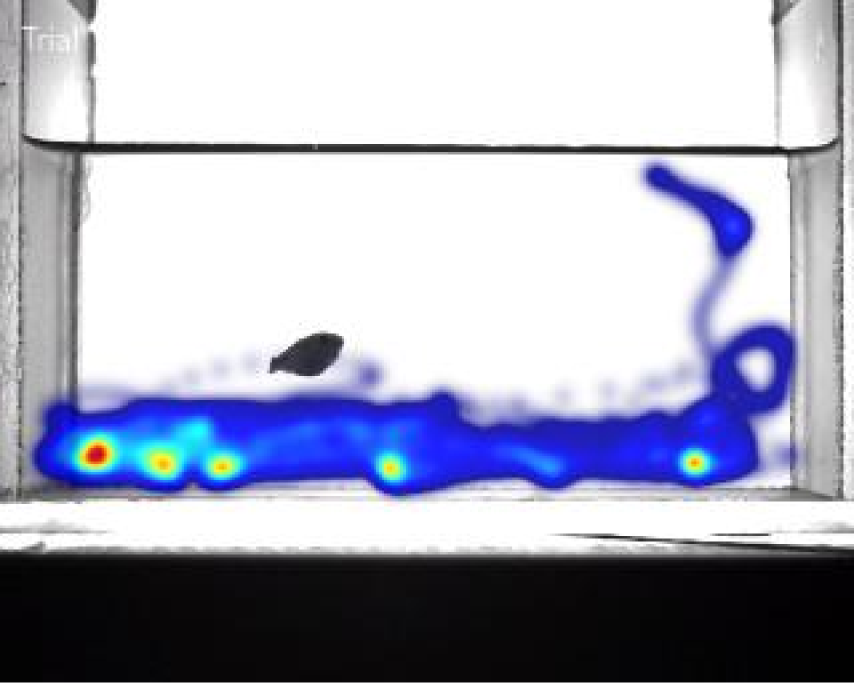


Trial 48

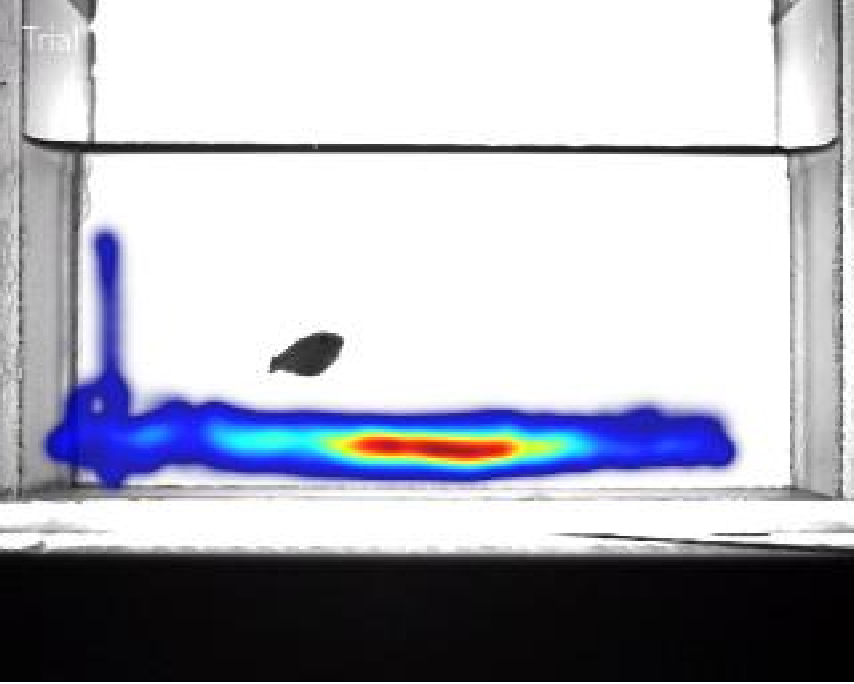


Trial 49

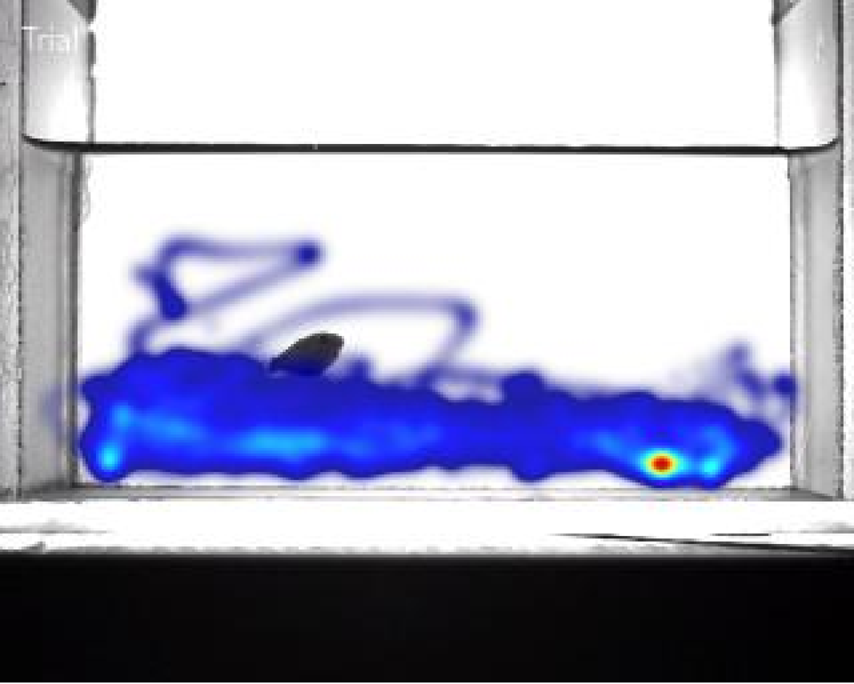


Trial 50

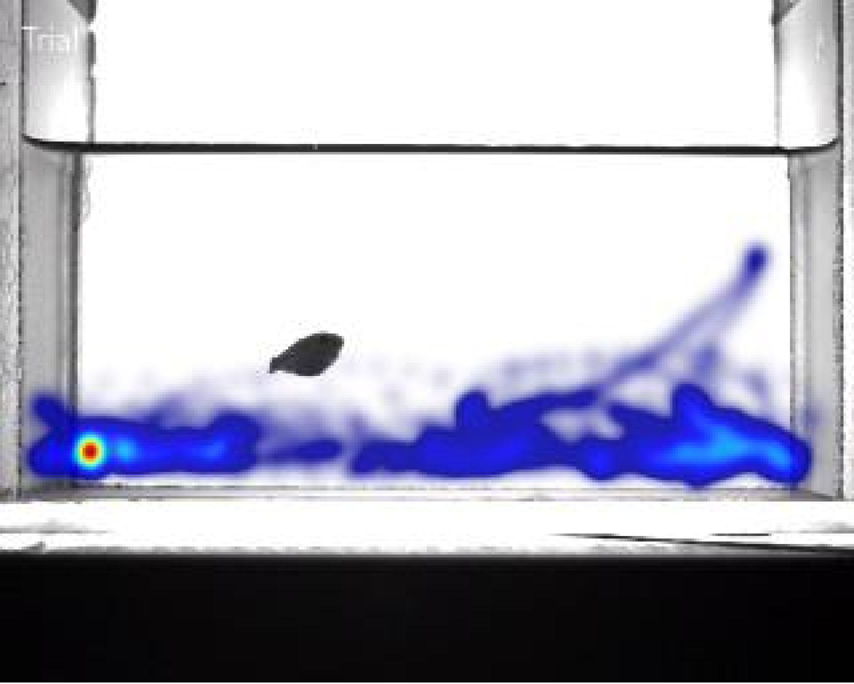



Trial 51

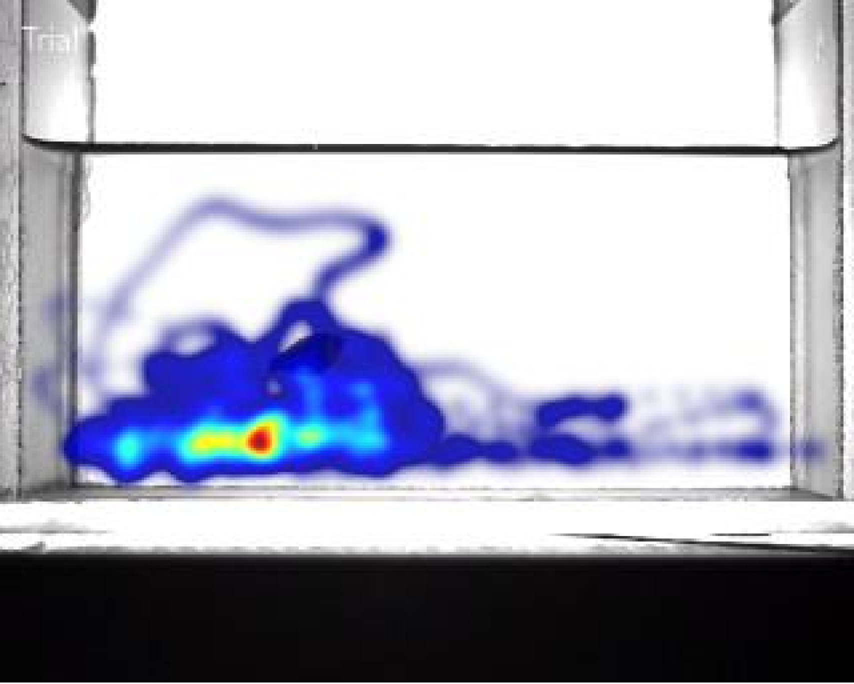


Trial 52

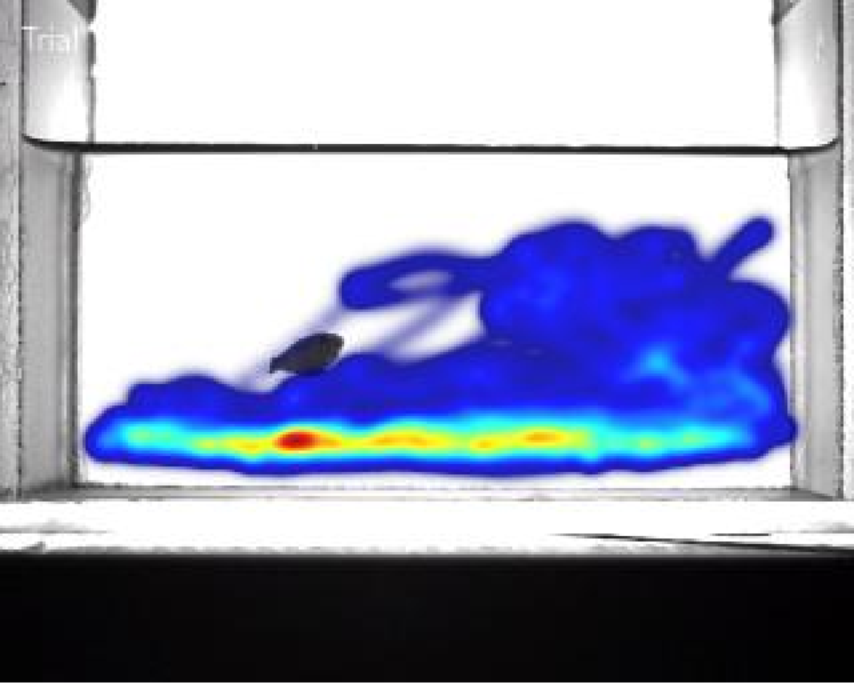



Trial 53

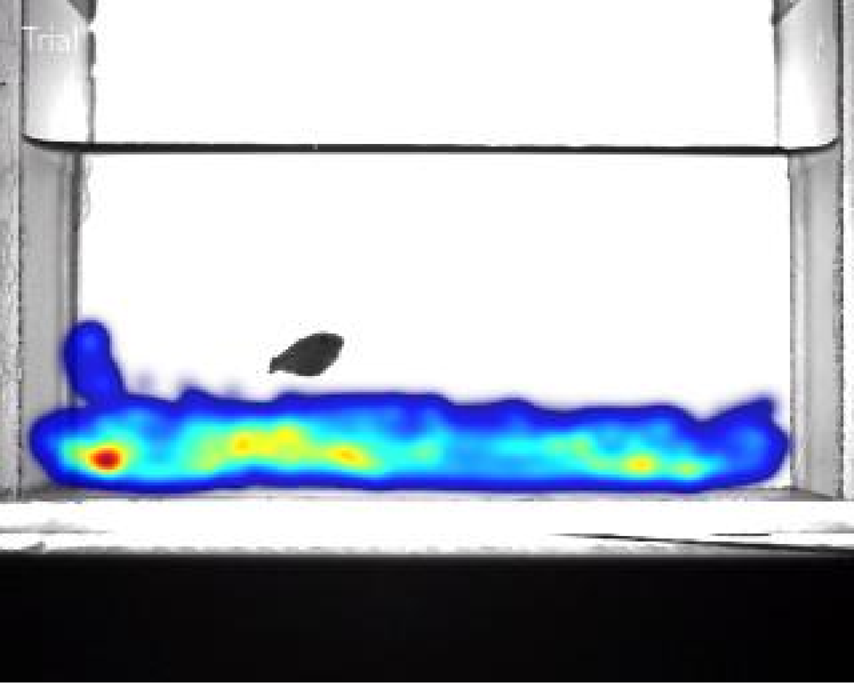


Trial 54

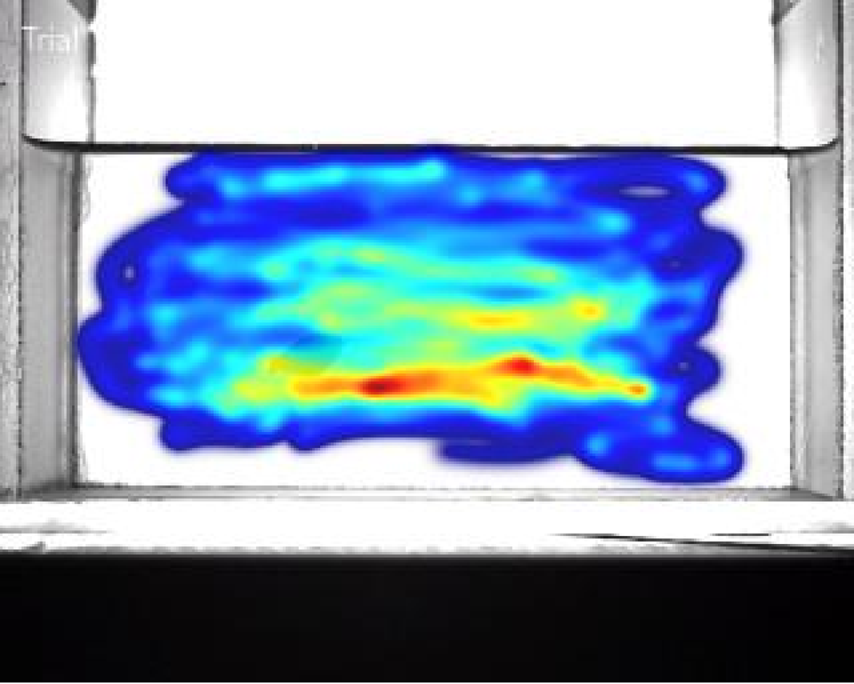


Trial 55

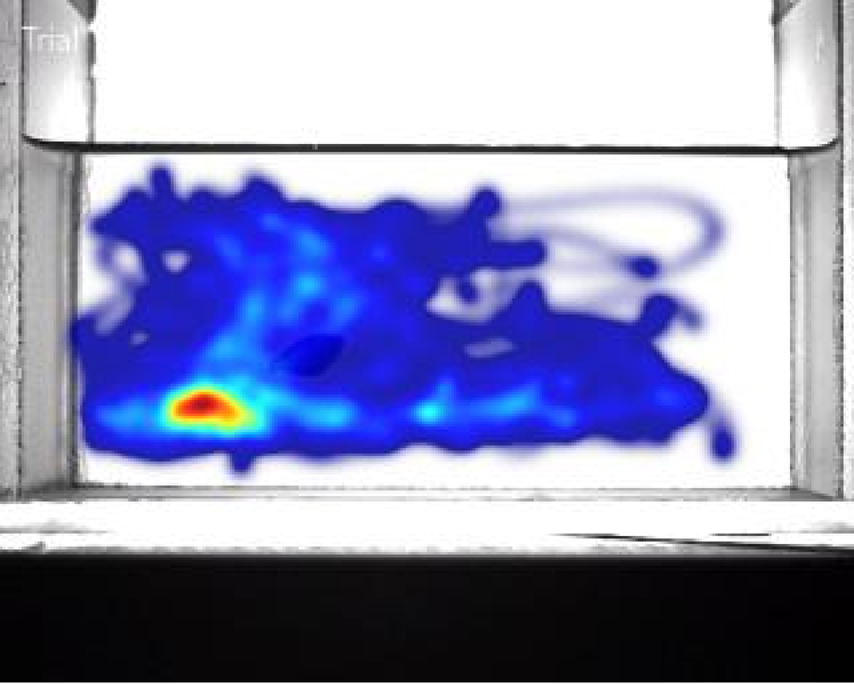


Trial 56

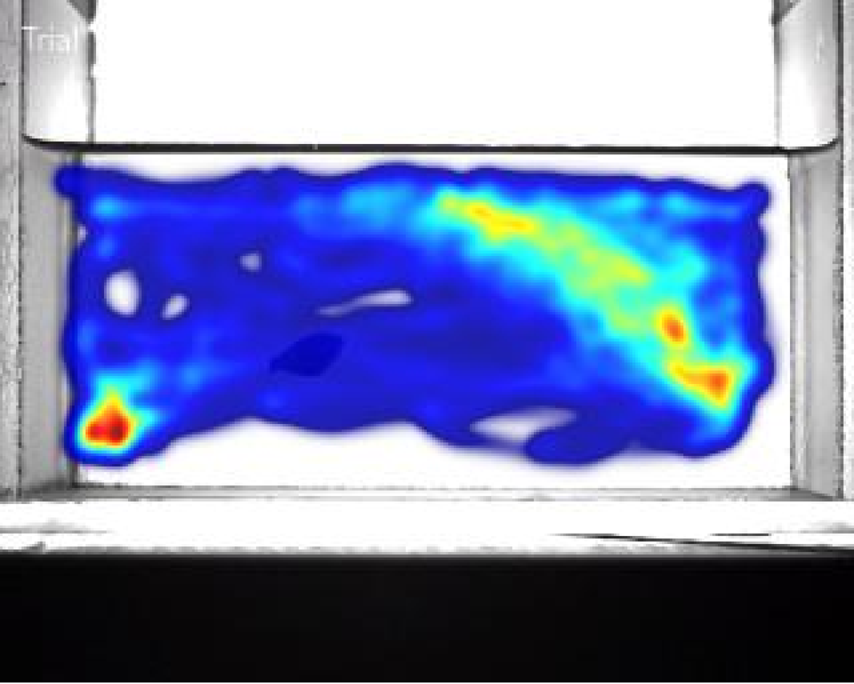


Trial 57

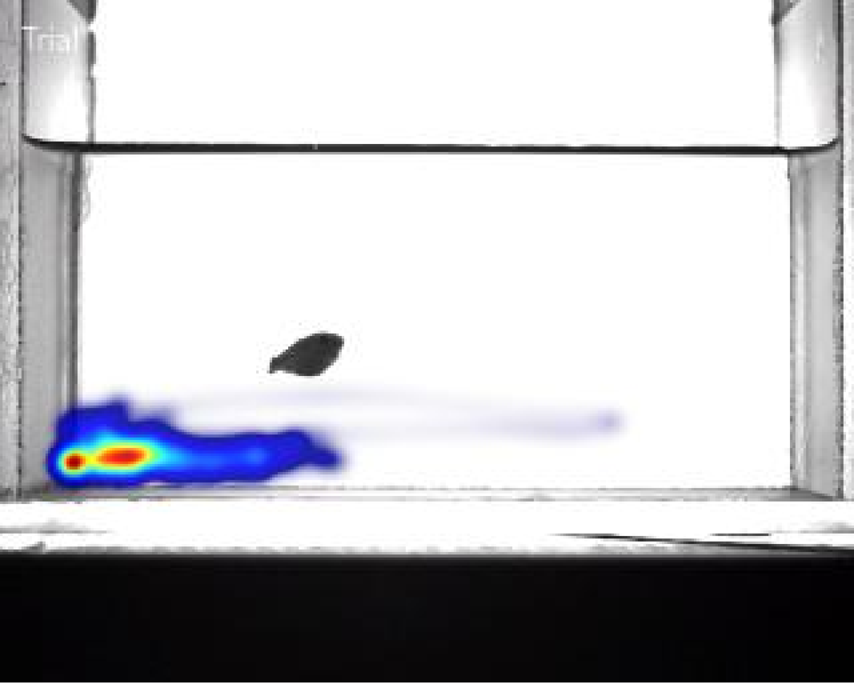


Trial 58

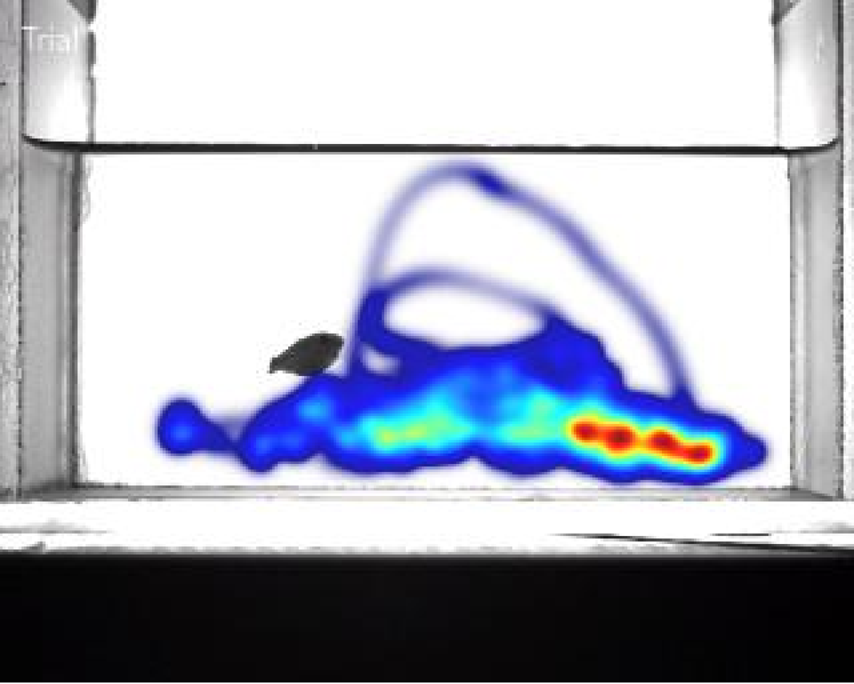


Trial 59

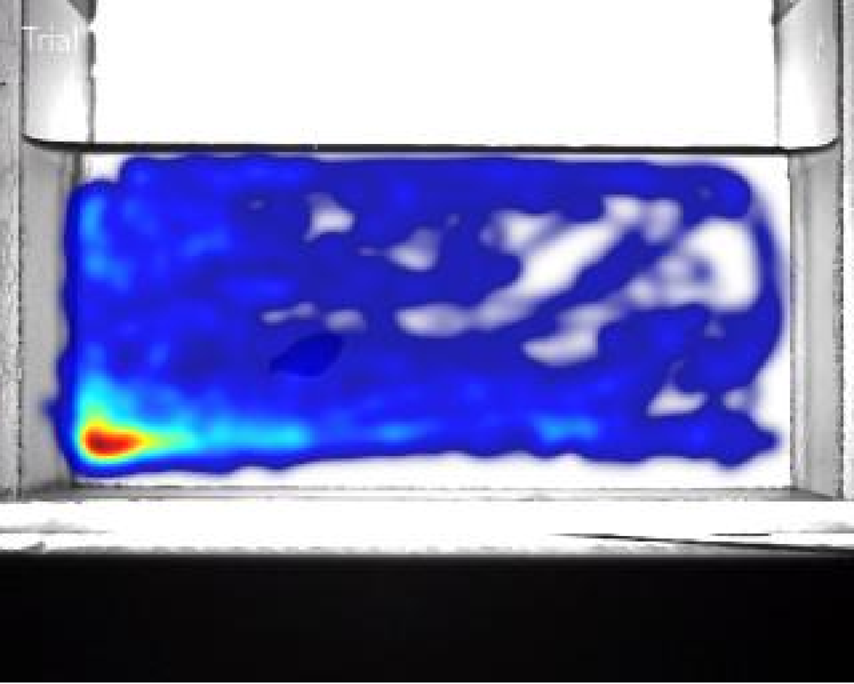


Trial 60

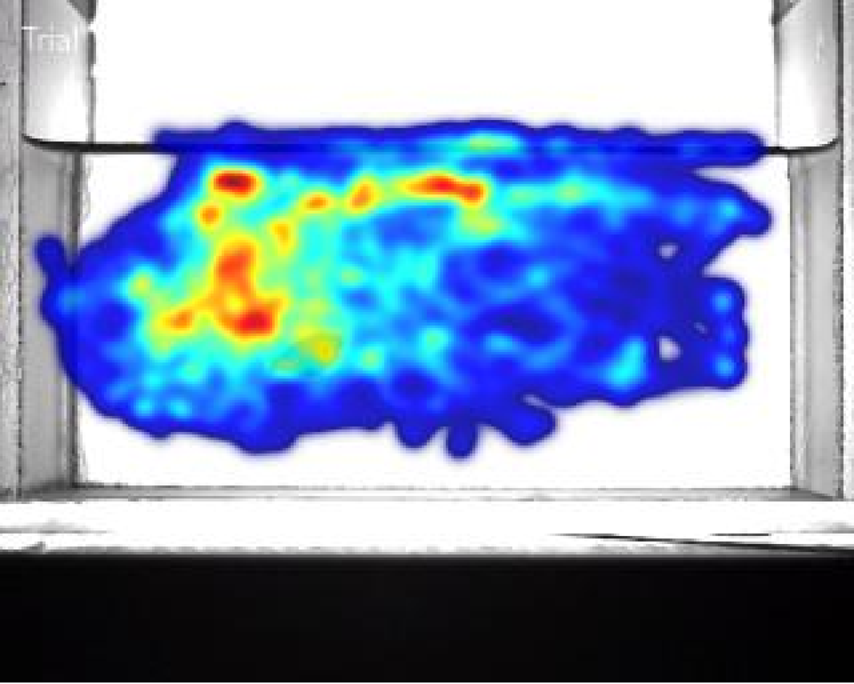


Trial 61

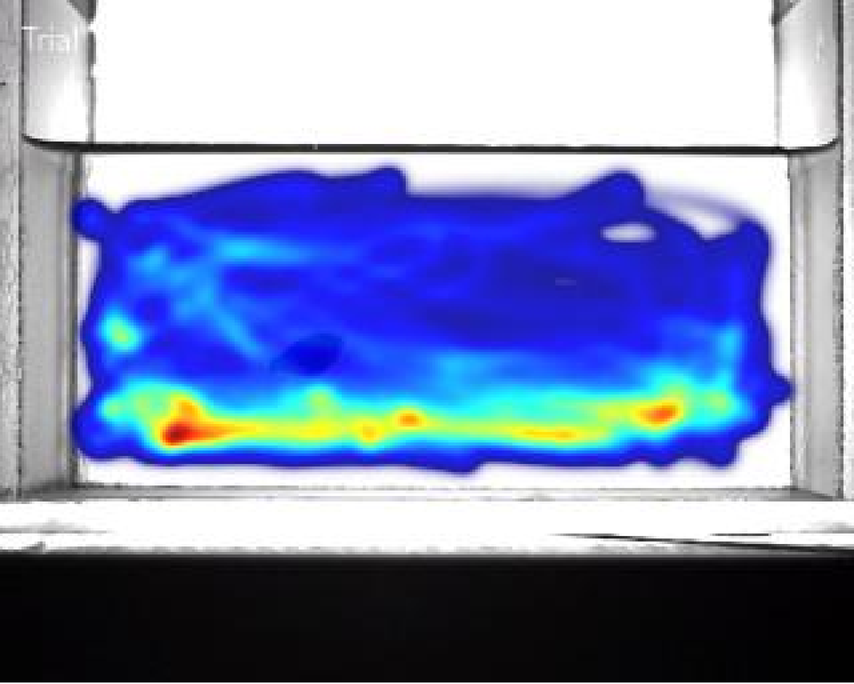


Trial 62

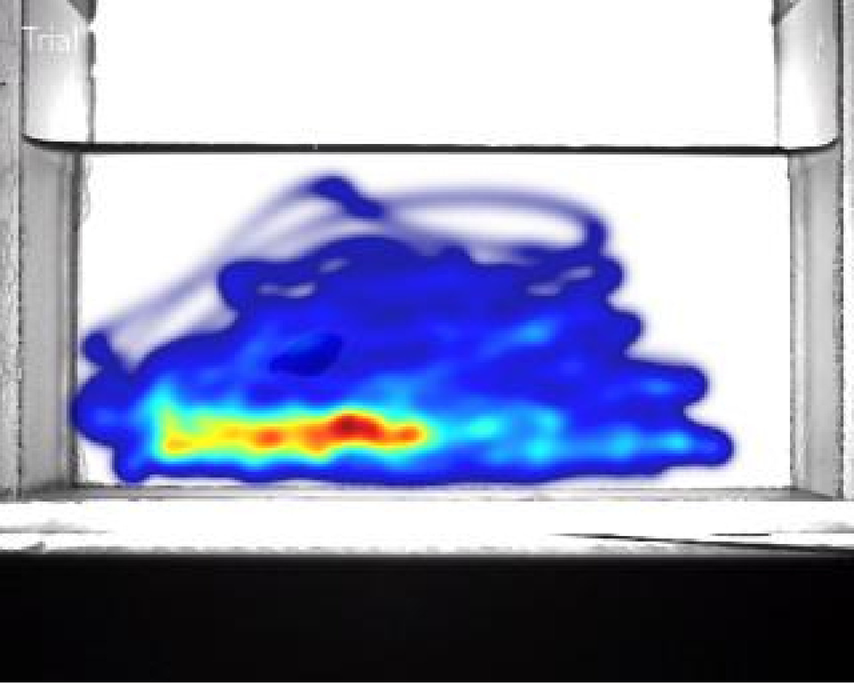


Trial 63

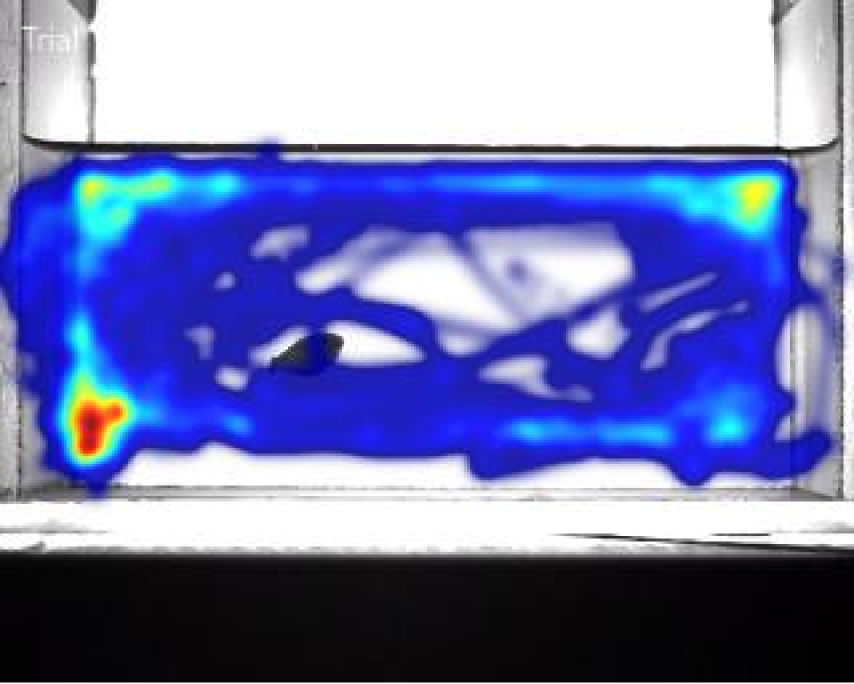


Trial 64

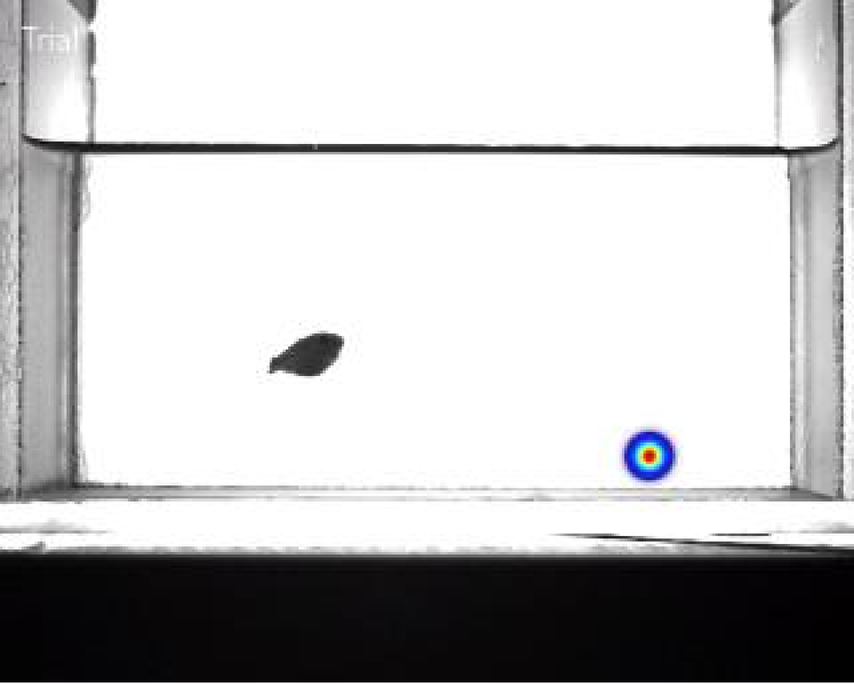


Trial 65

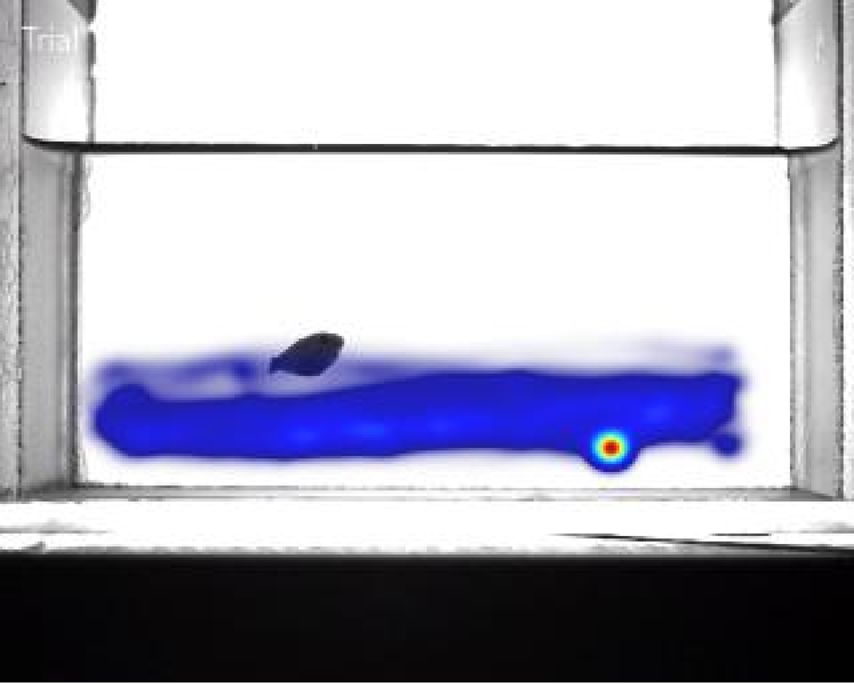


Trial 66

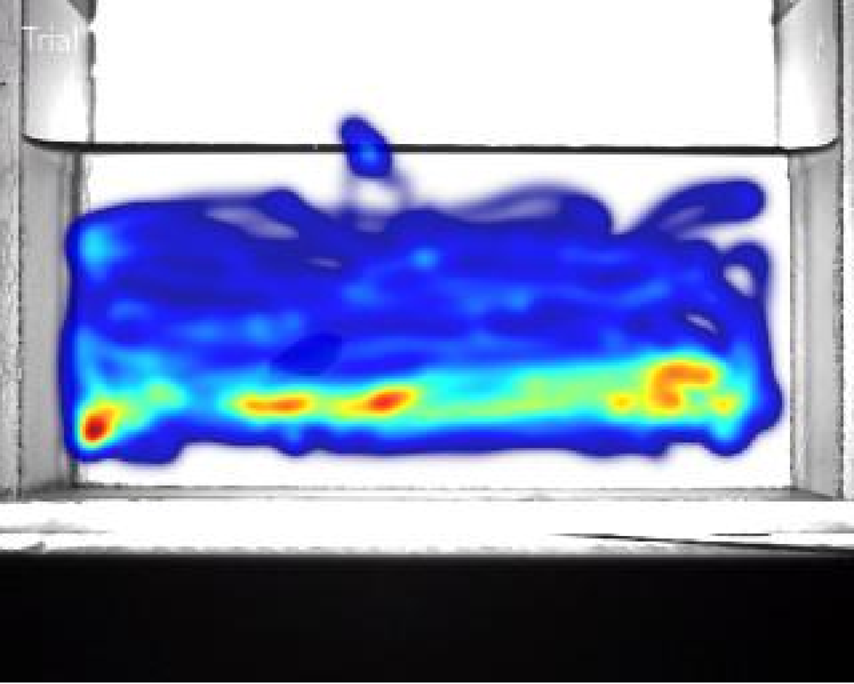


Trial 67

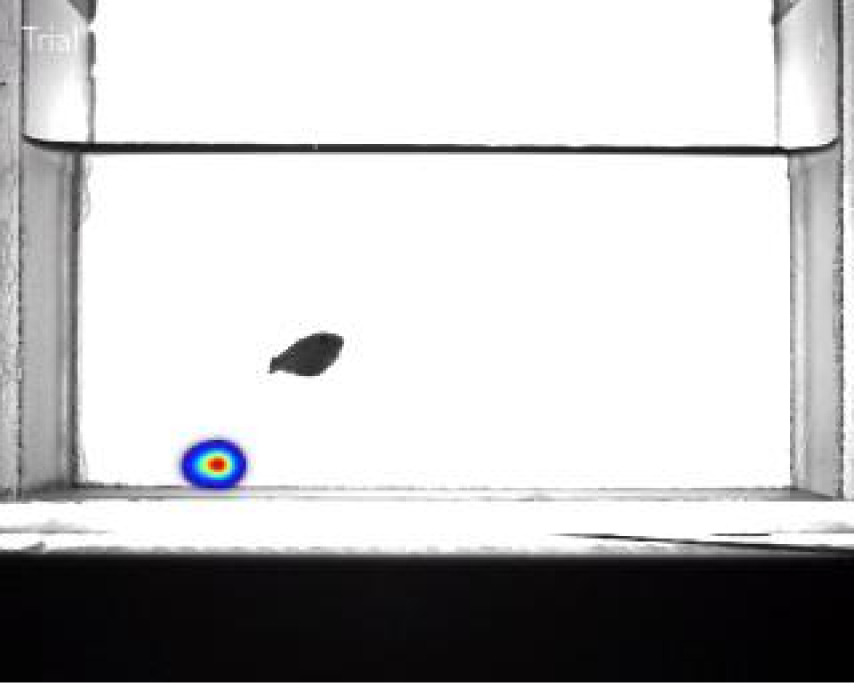


Trial 68

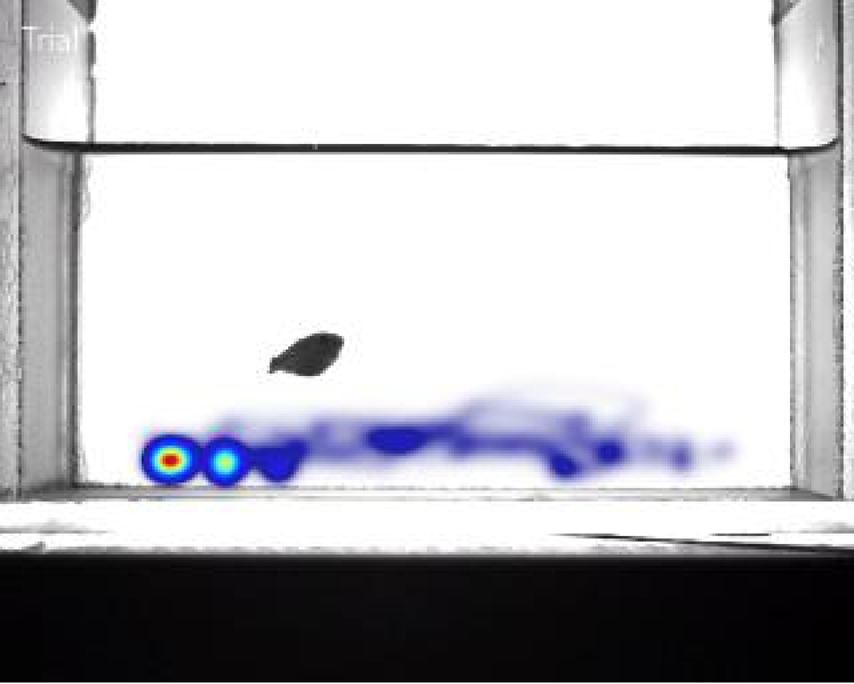



Trial 69

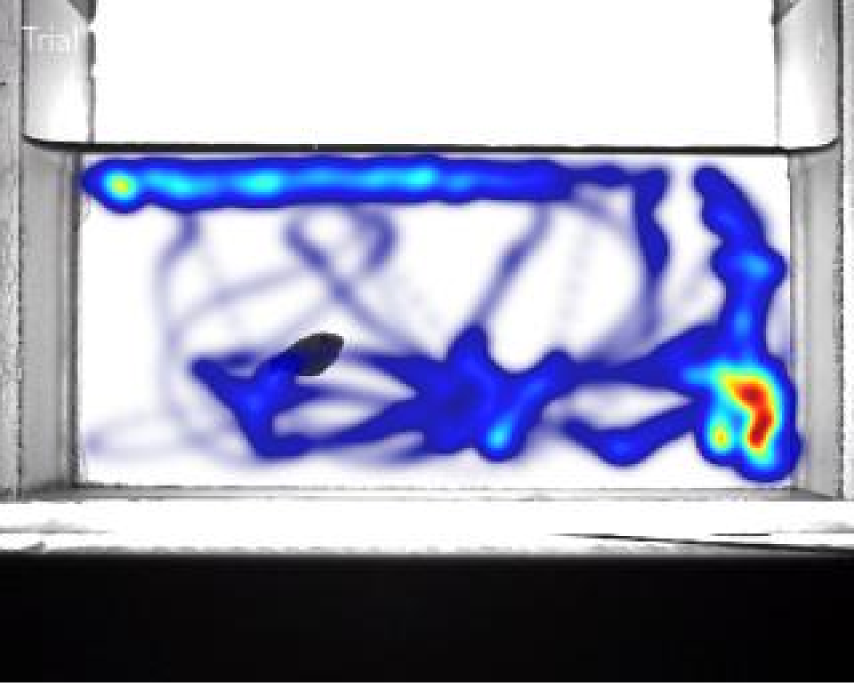


Trial 70

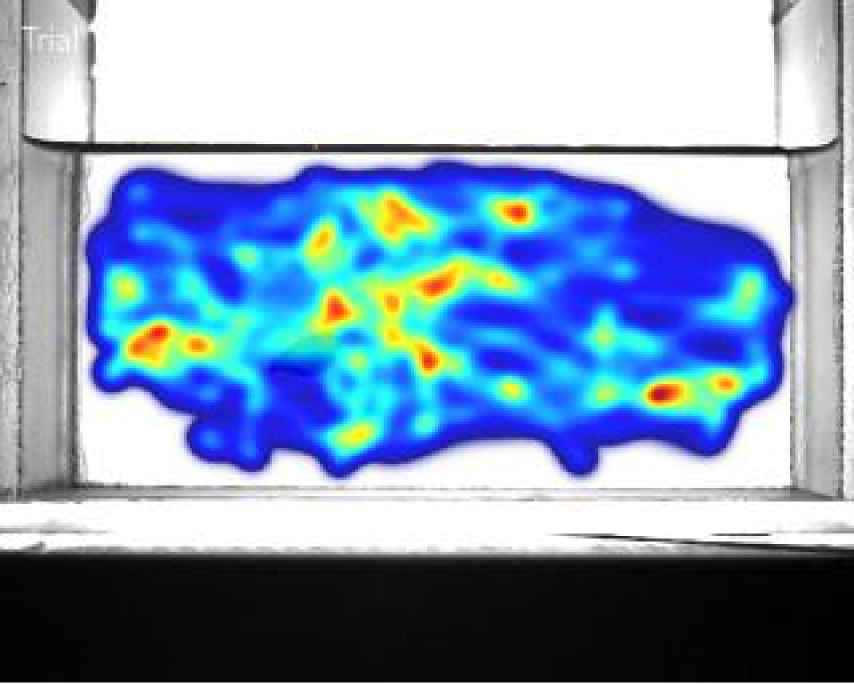


Trial 71

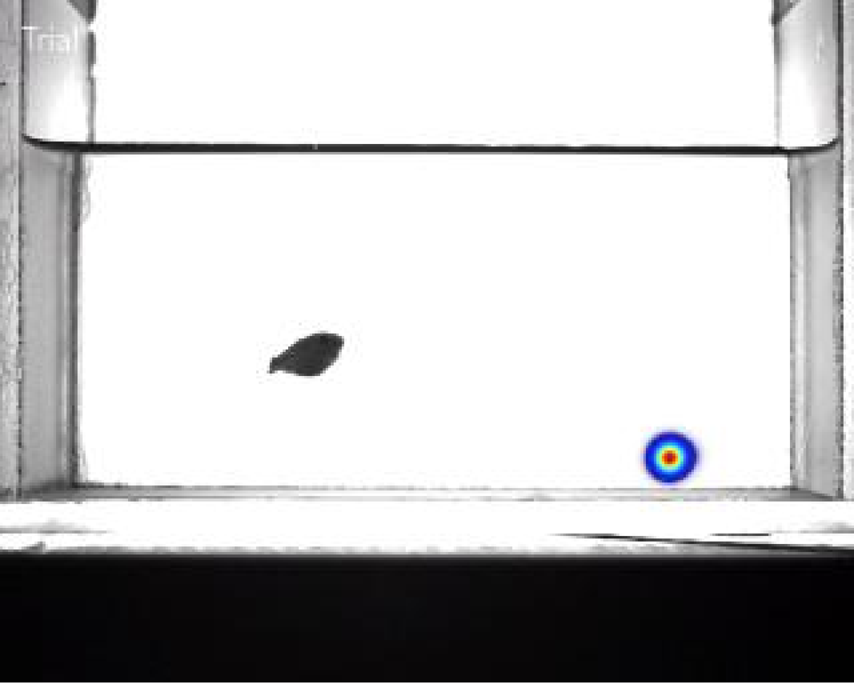


Trial 72

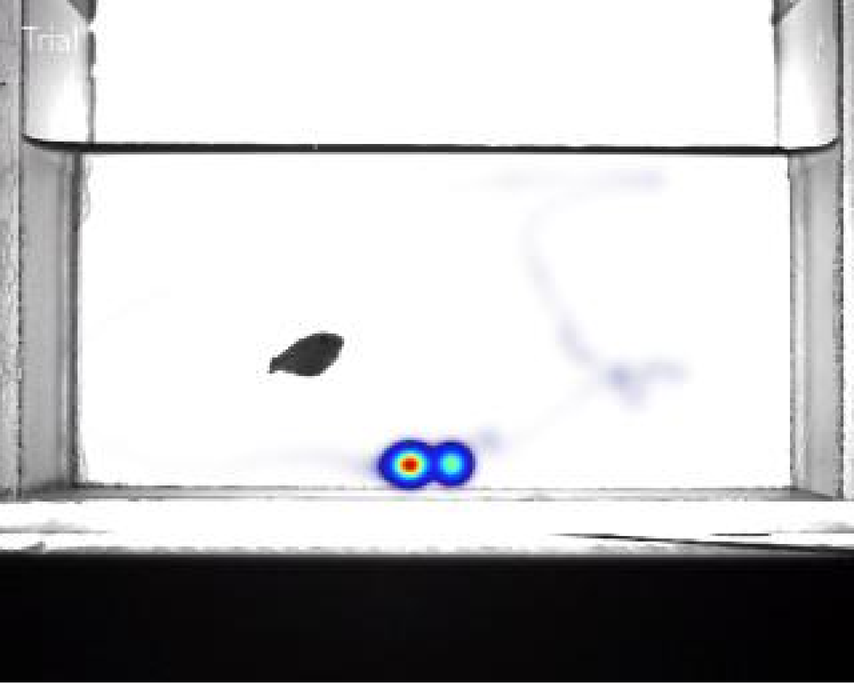


Trial 73

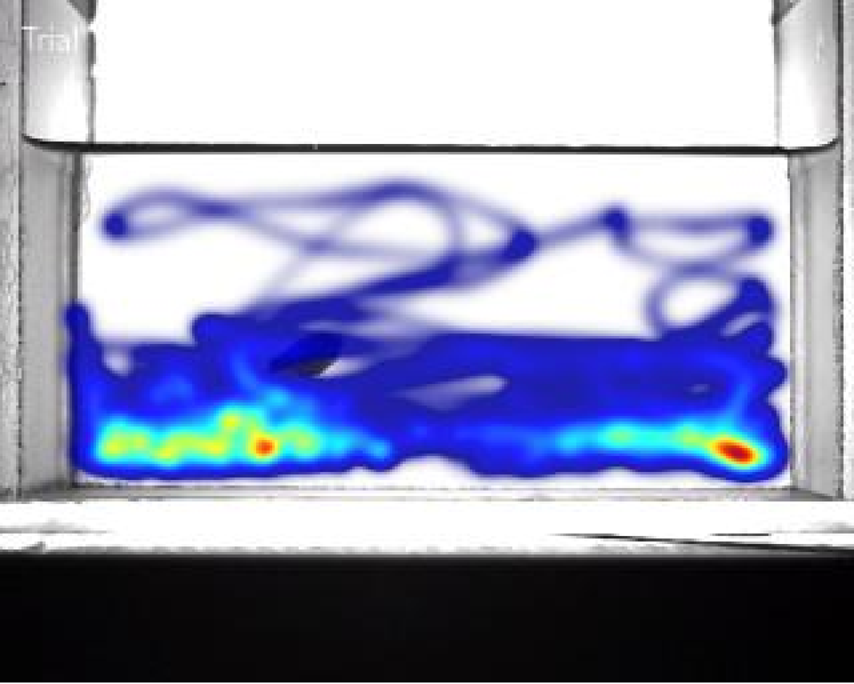


Trial 74

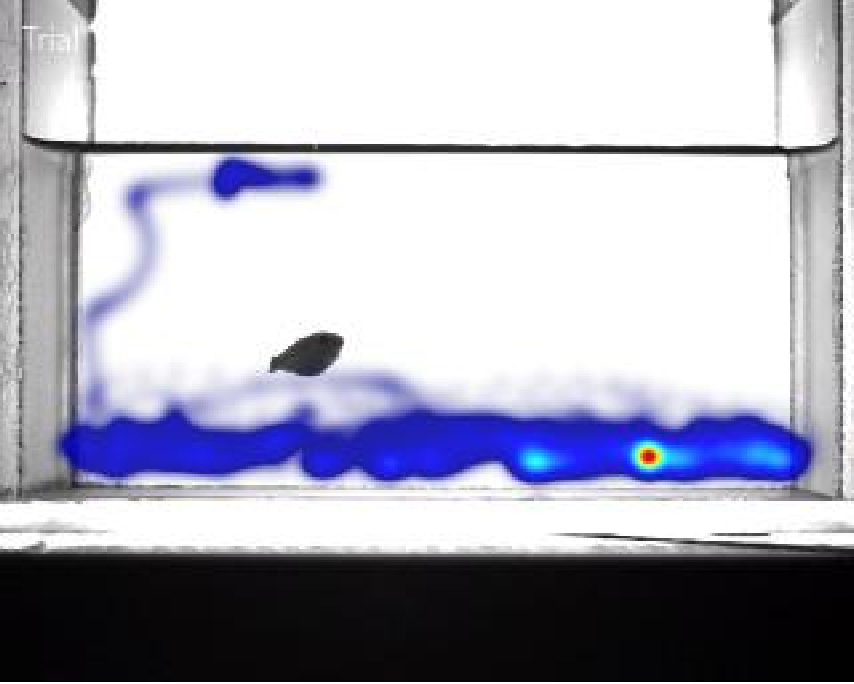


Trial 75

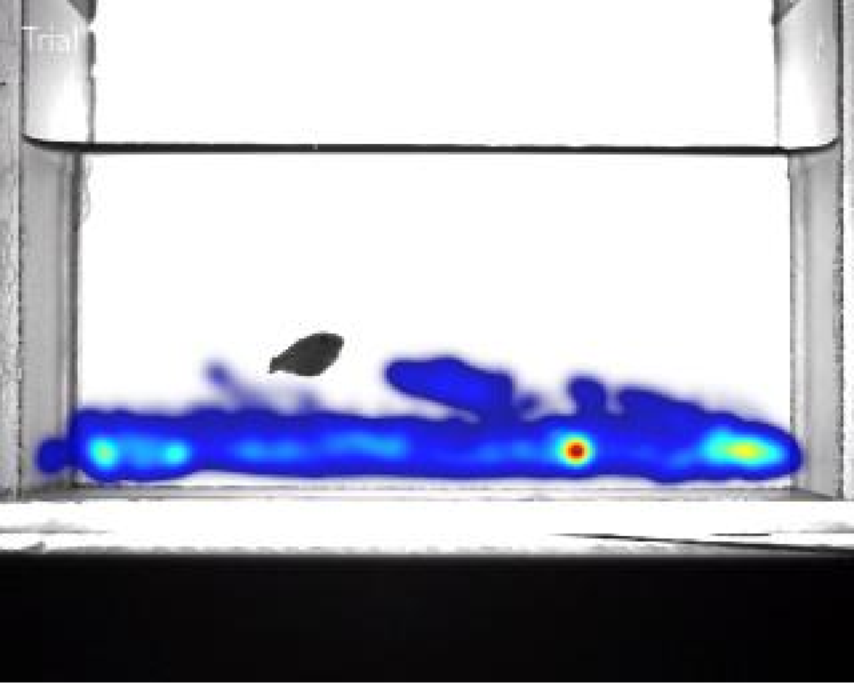



Trial 76

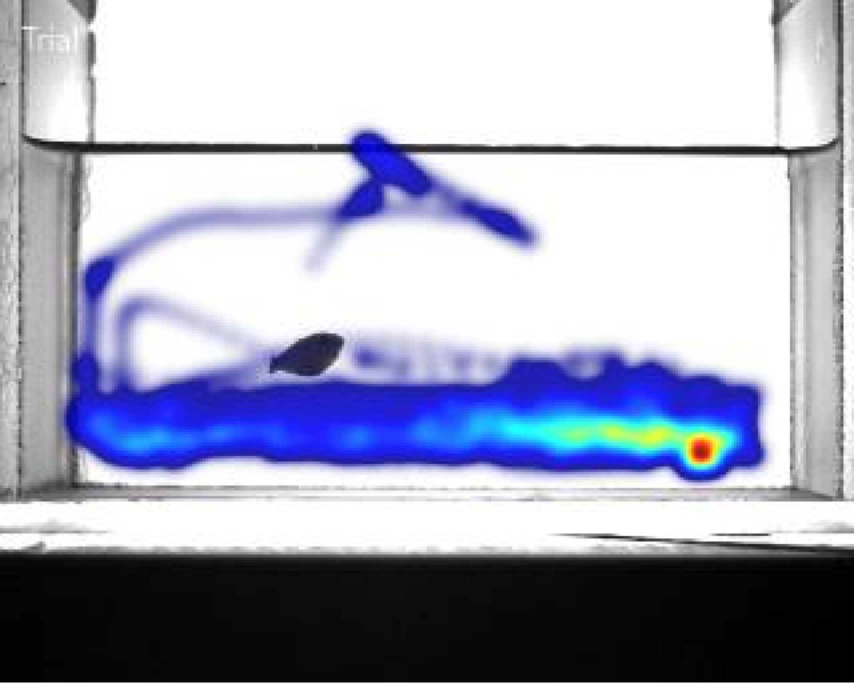


Trial 77

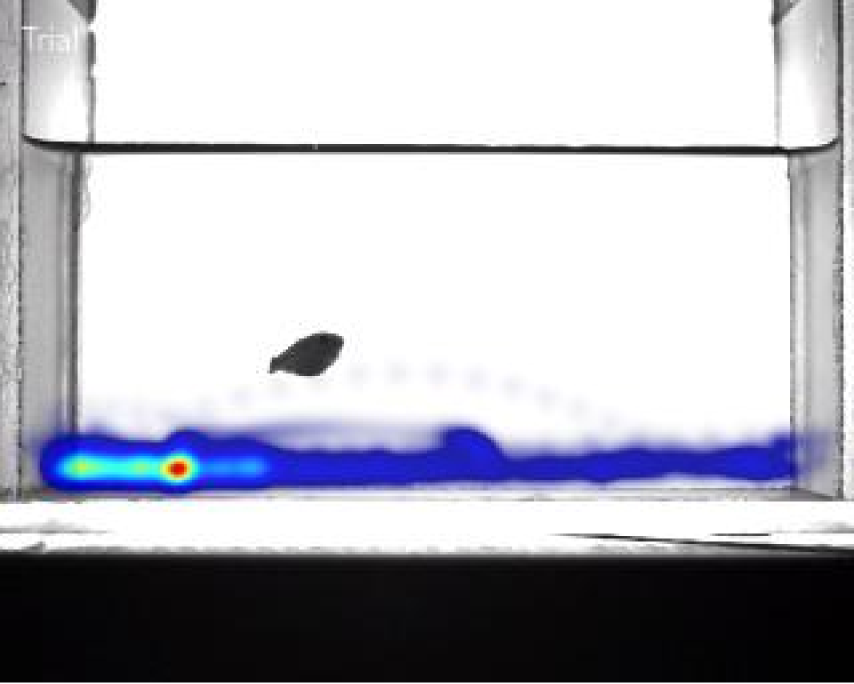


Trial 78

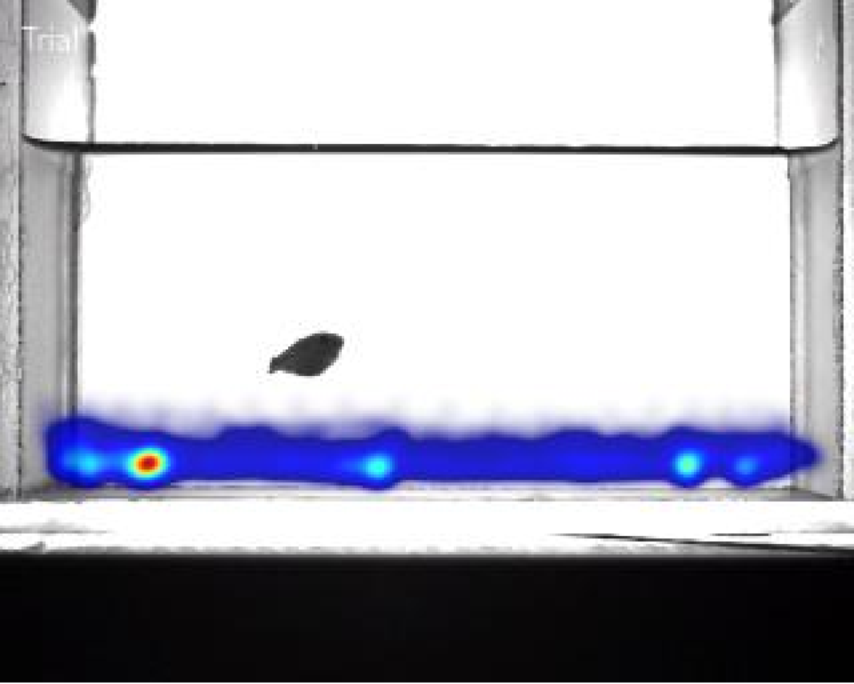


Trial 79

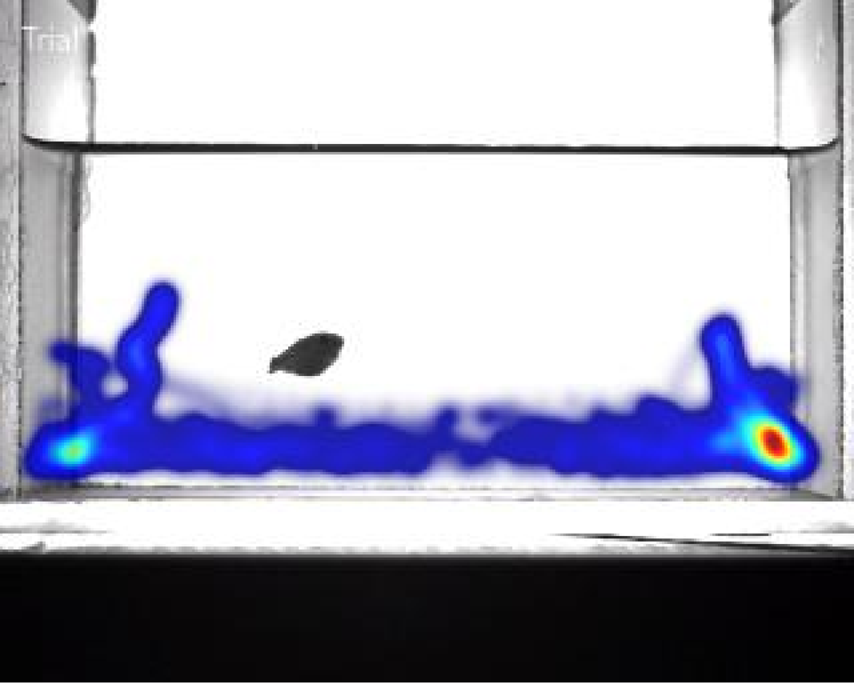


Trial 80

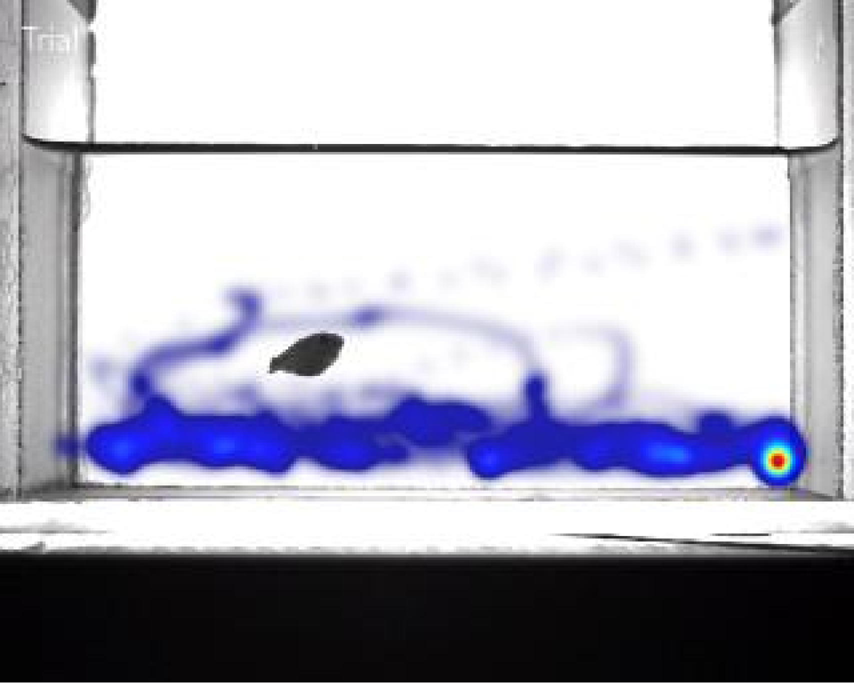



Trial 81

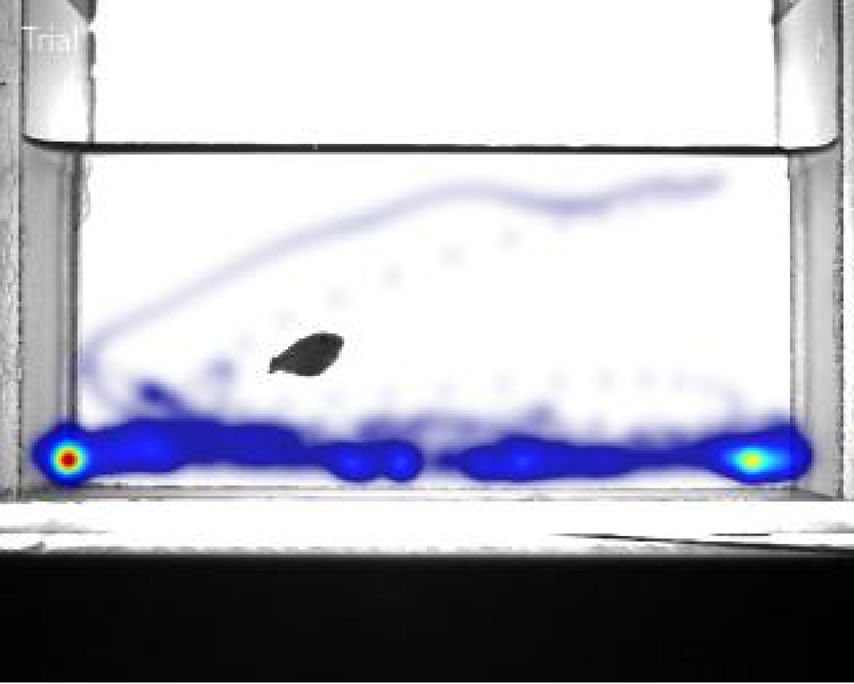


Trial 82

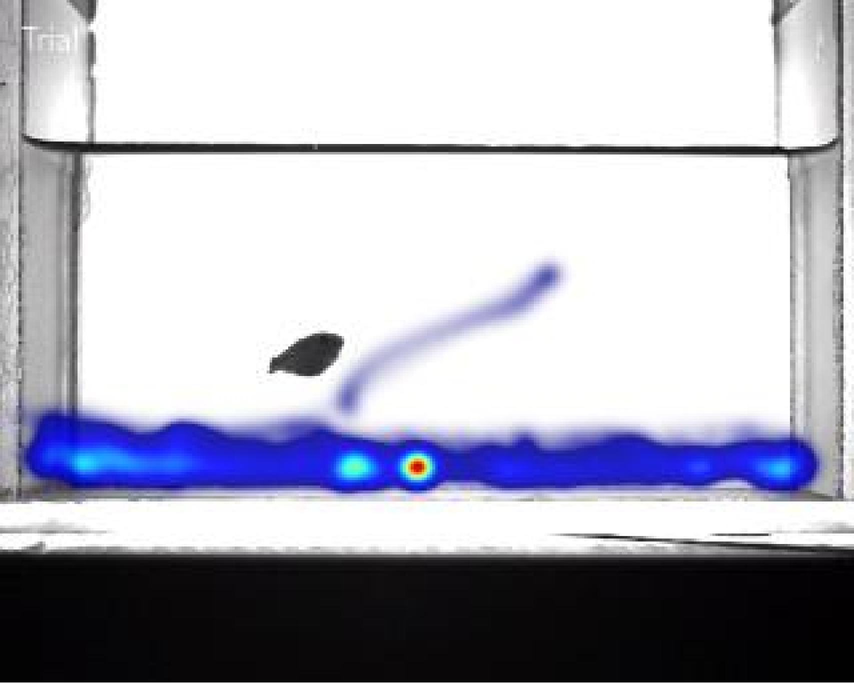



Trial 83

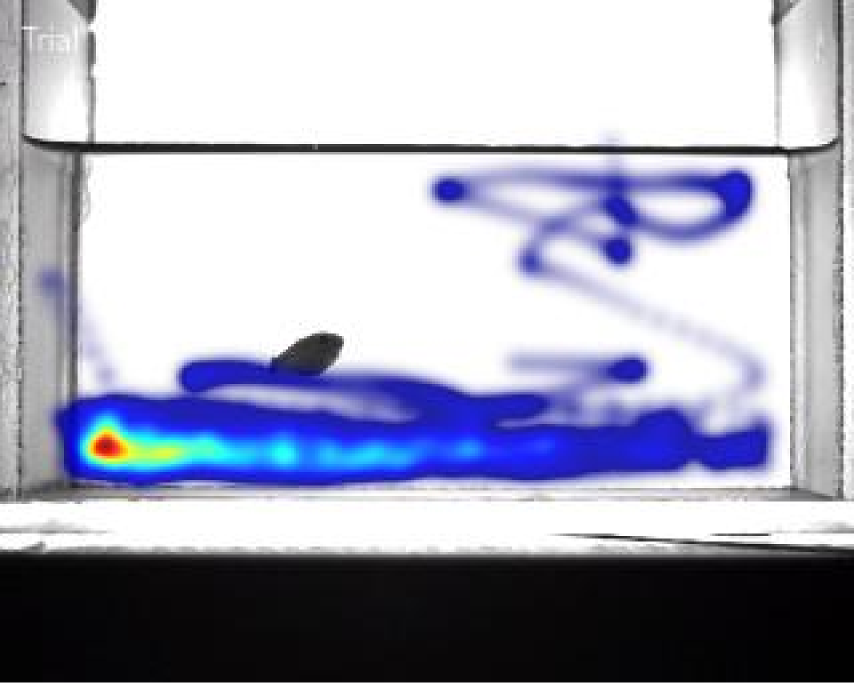



Trial 84

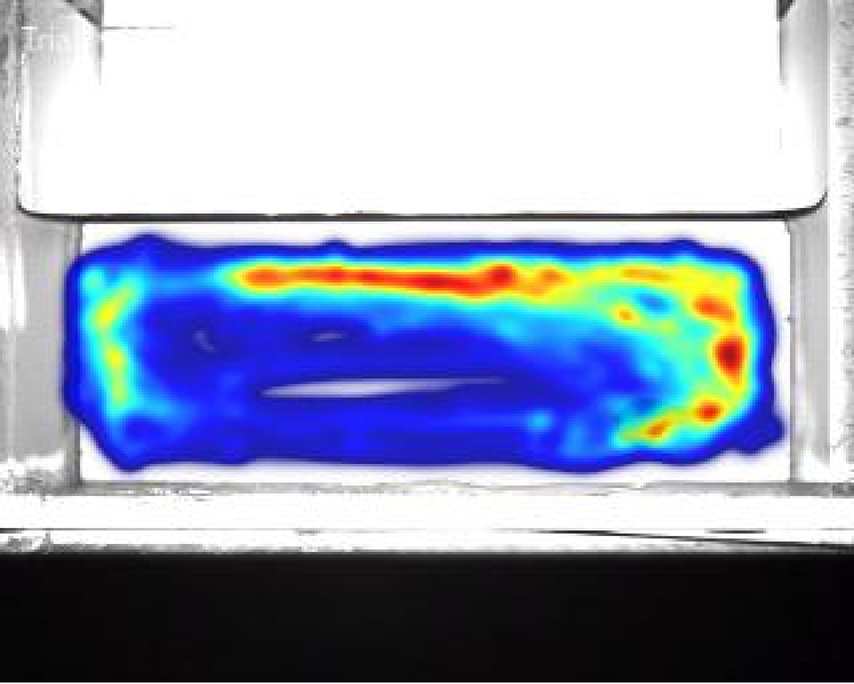

Trial 85

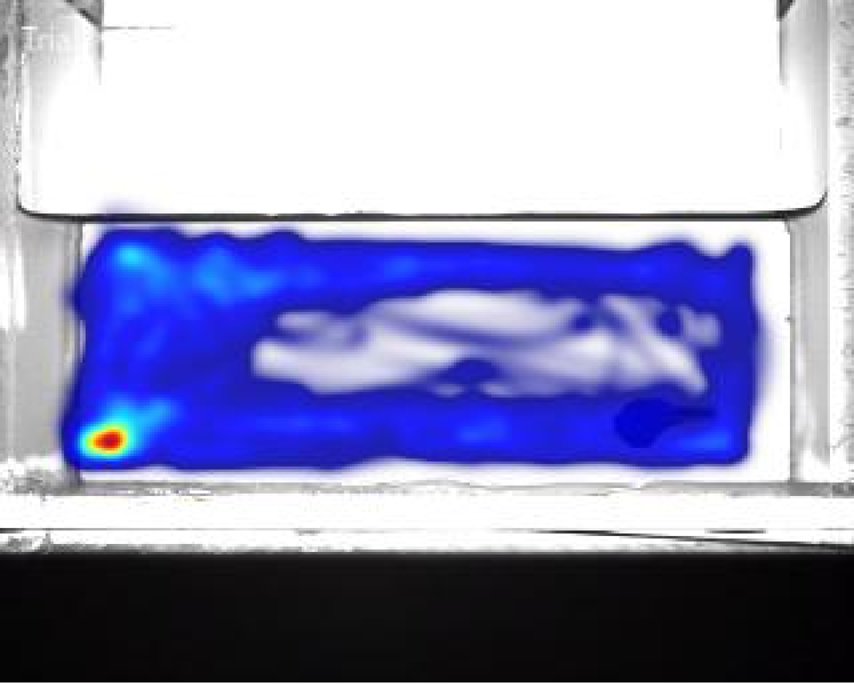

Trial 86

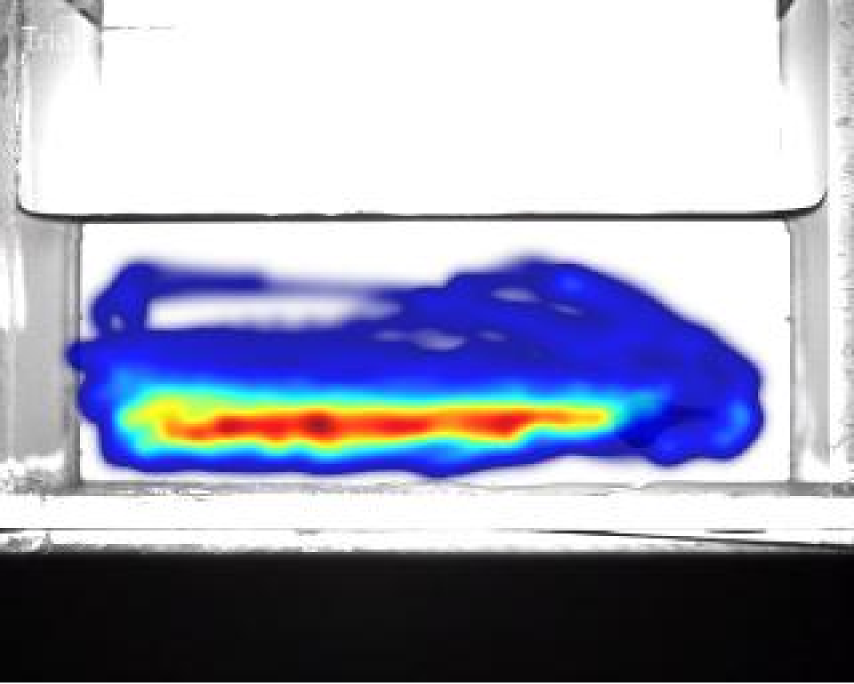

Trial 87

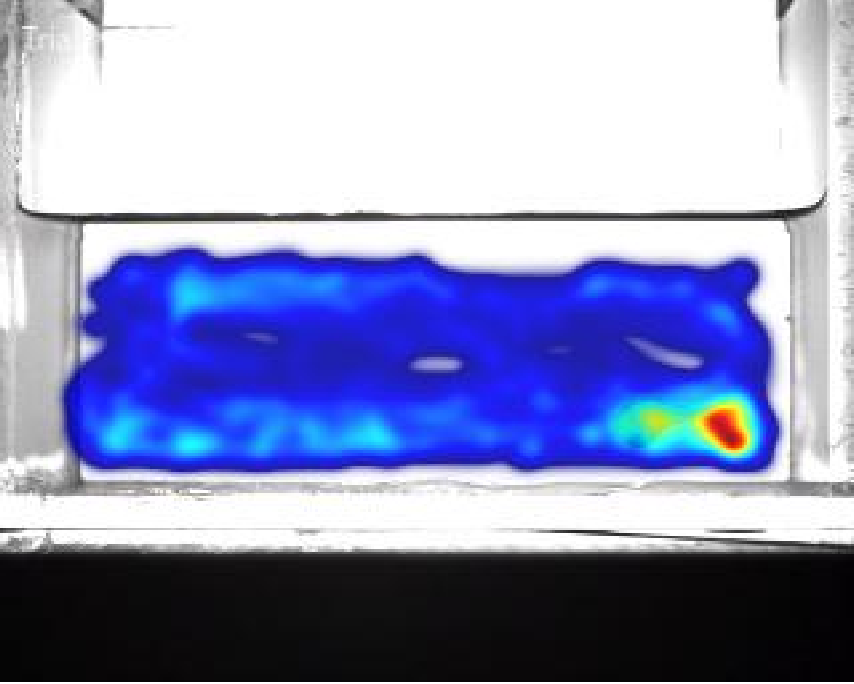

Trial 88

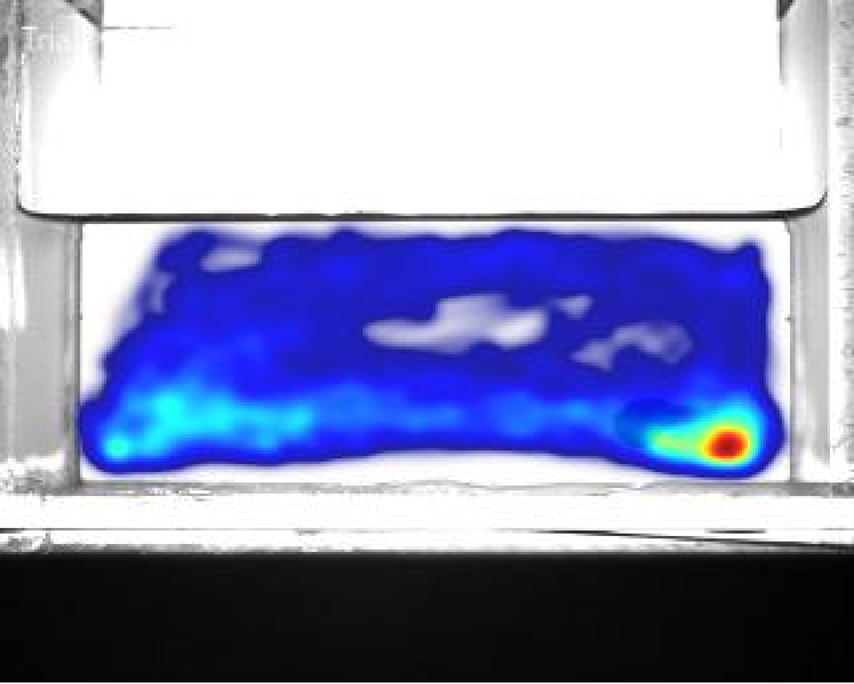

Trial 89

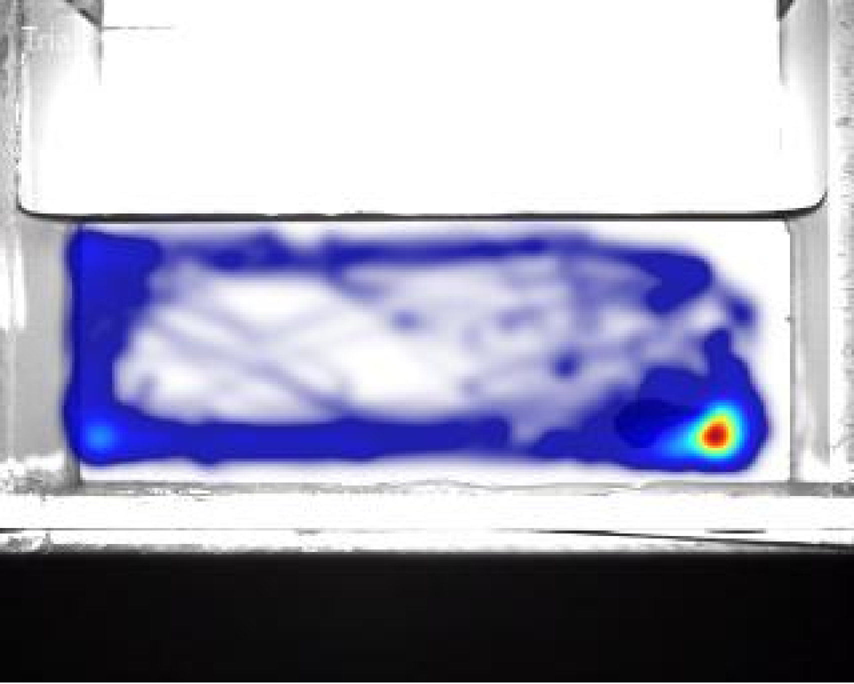

Trial 90

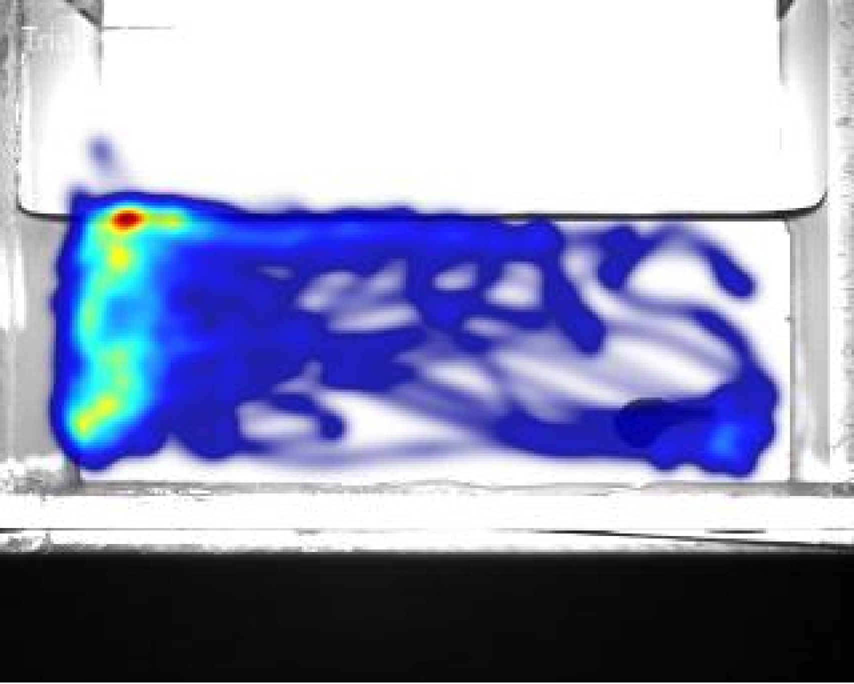

Trial 91

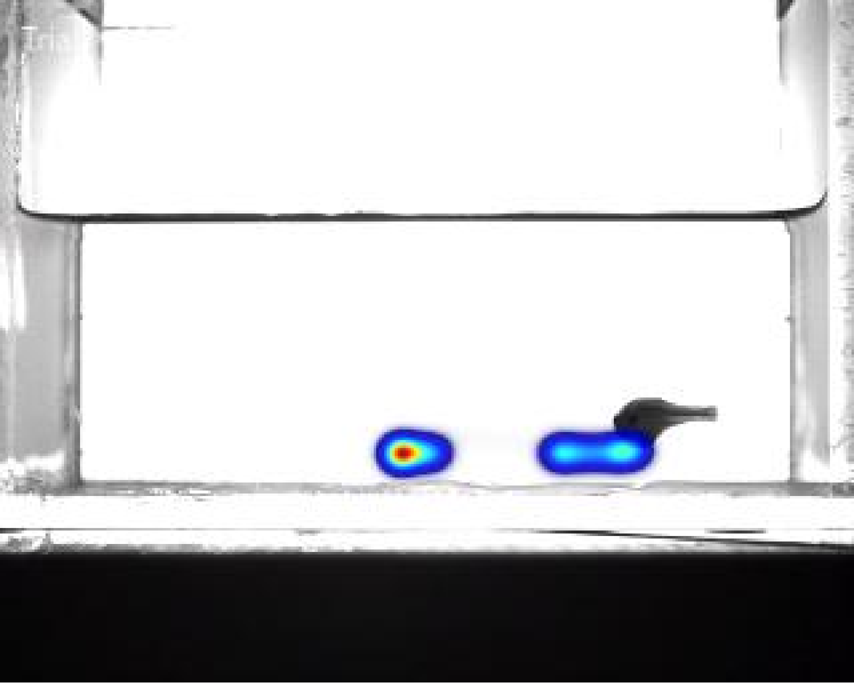

Trial 92

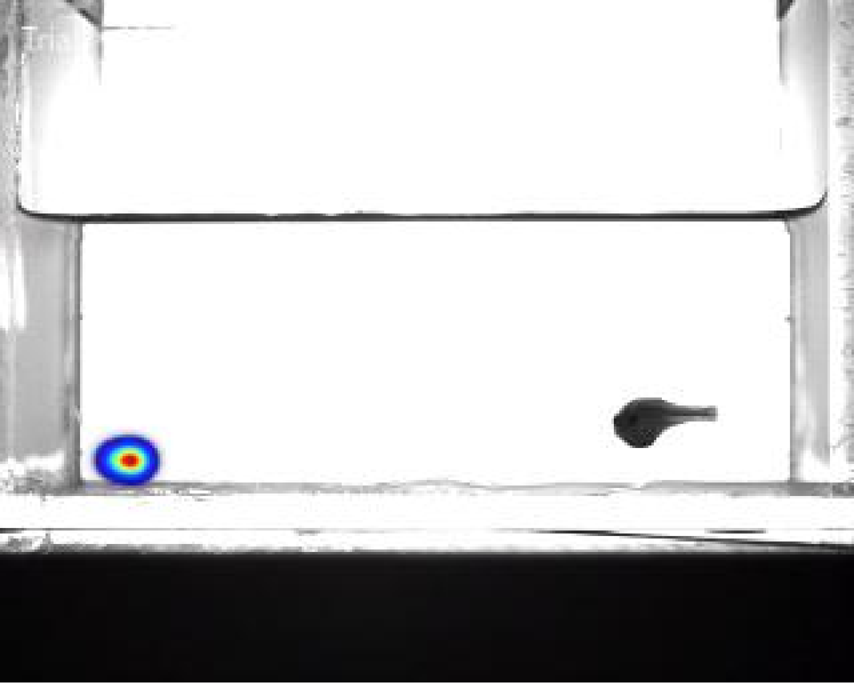

Trial 93

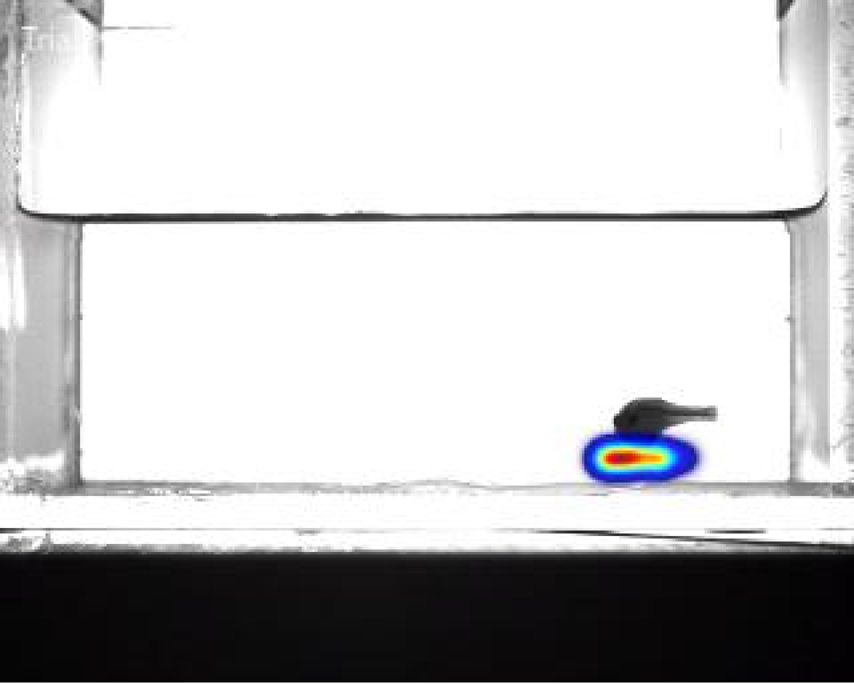

Trial 94

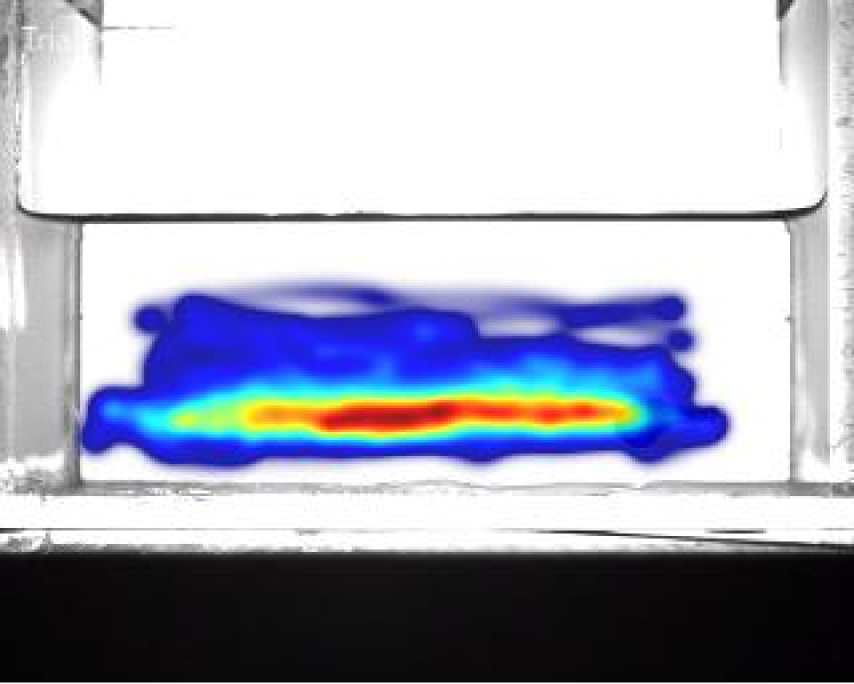

Trial 95

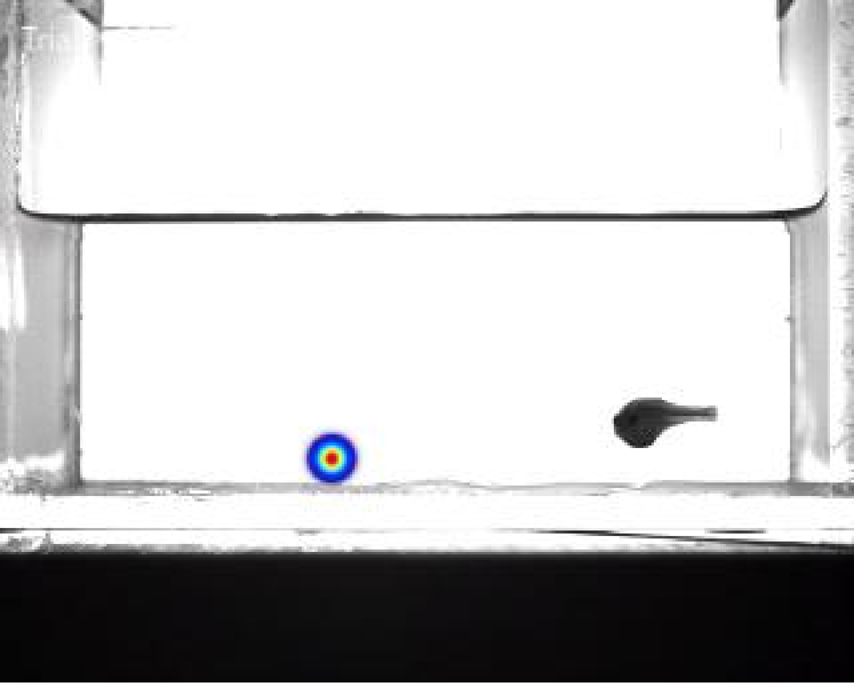

Trial 96

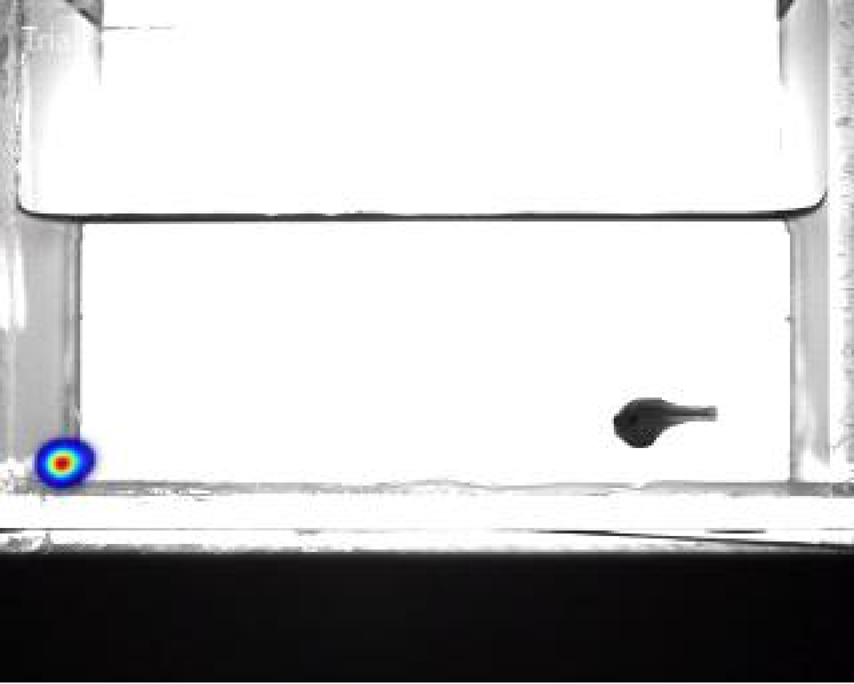

Trial 97

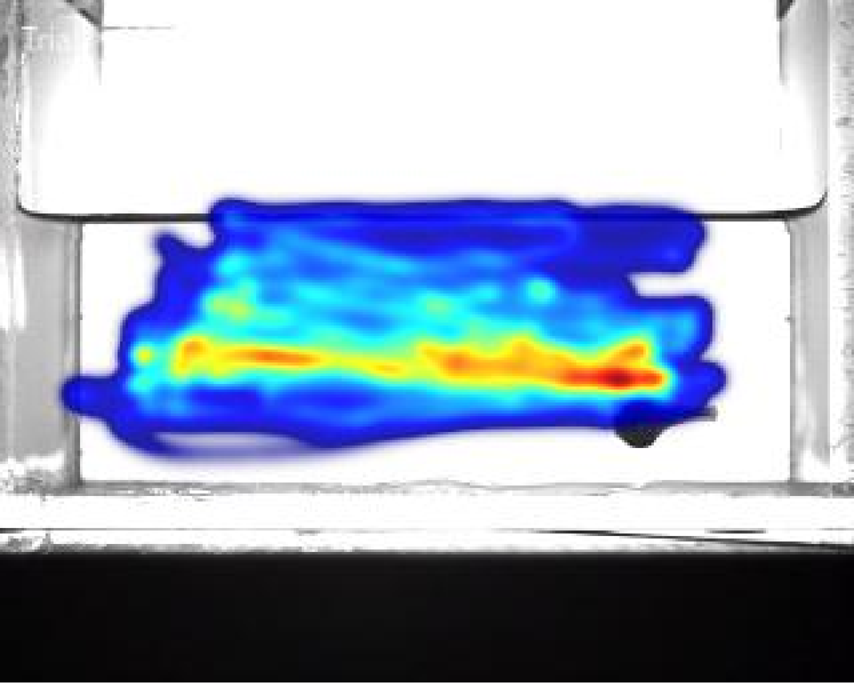

Trial 98

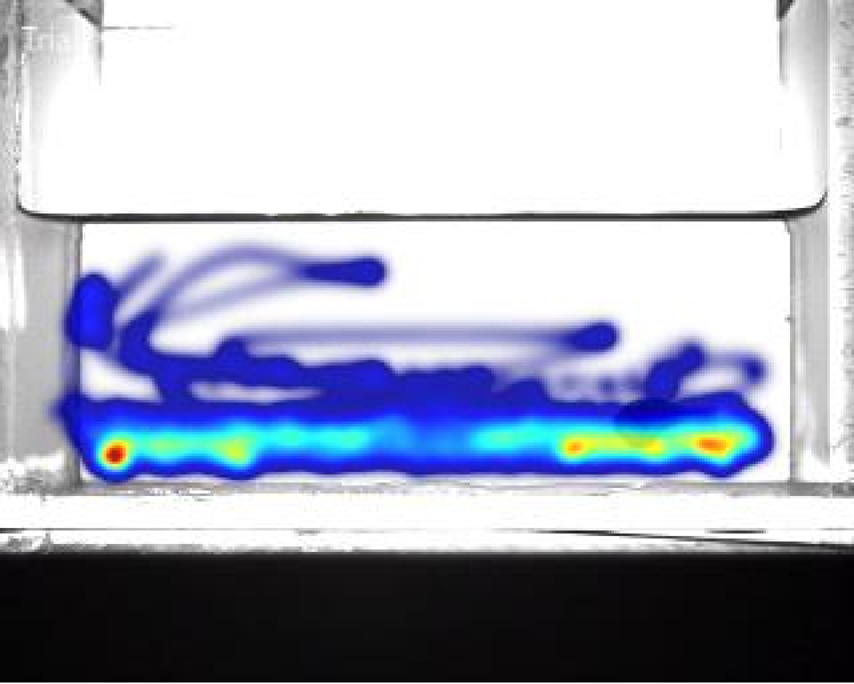

Trial 99

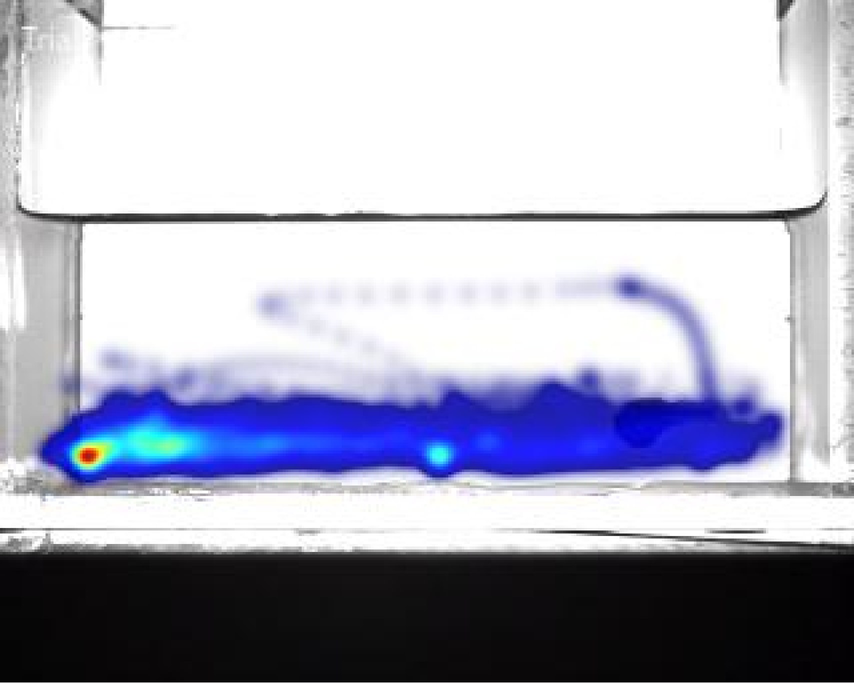

Trial 100

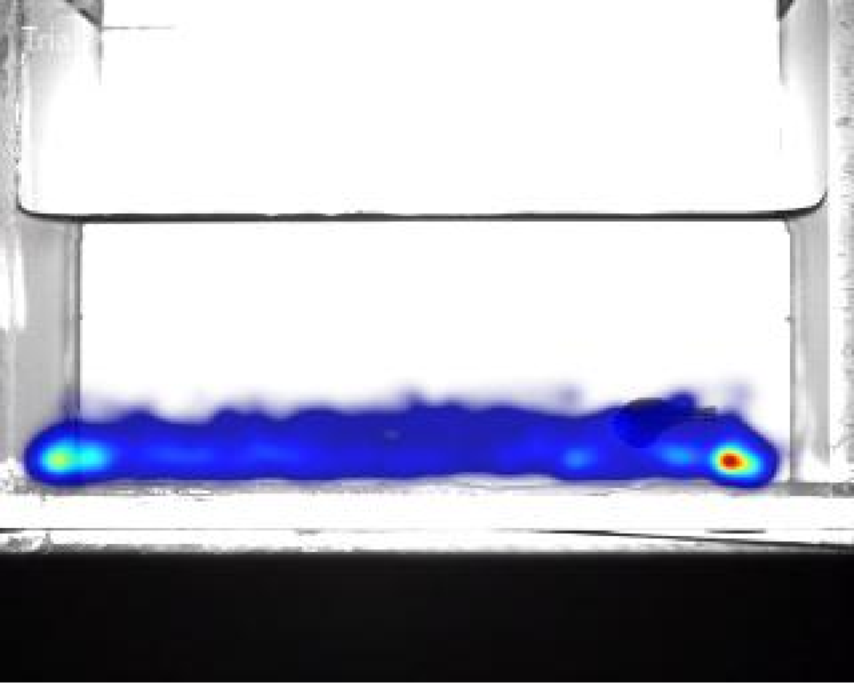

Trial 101

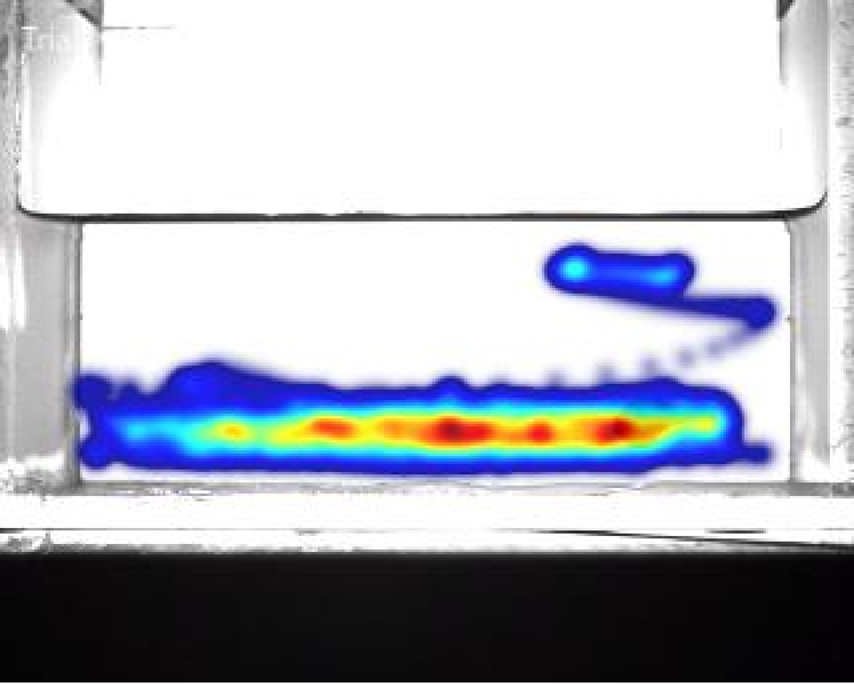

Trial 102

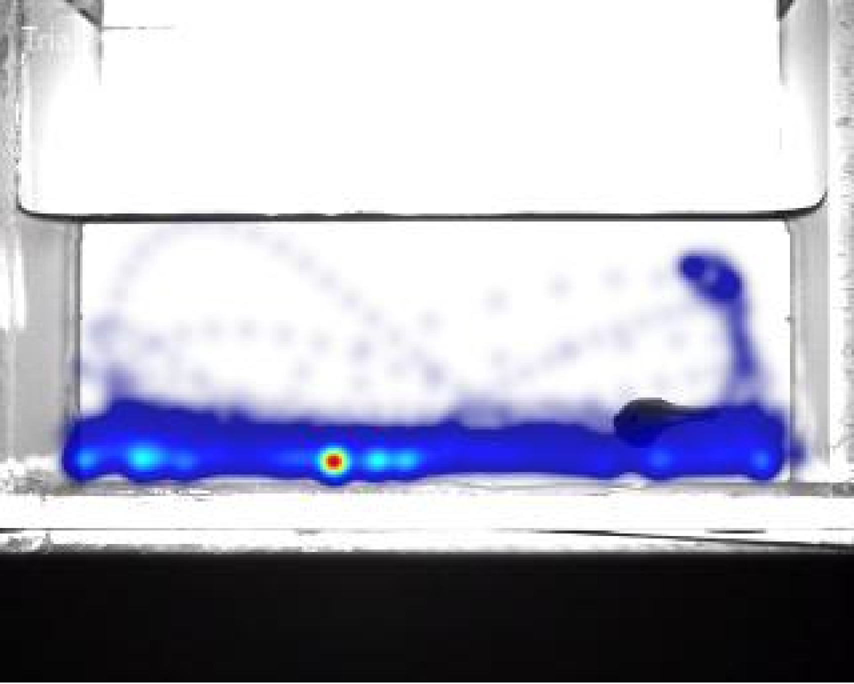

Trial 103

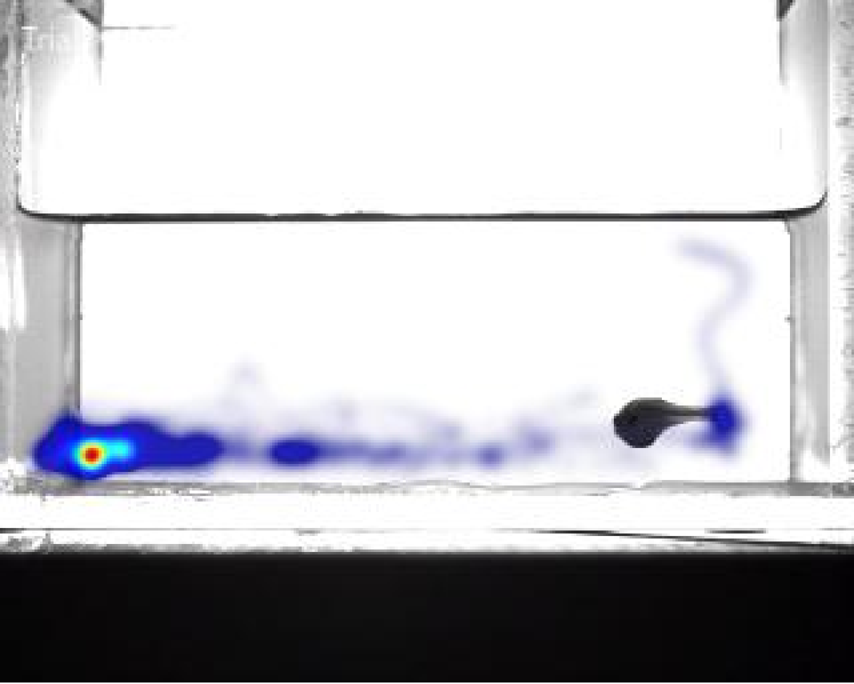

Trial 104

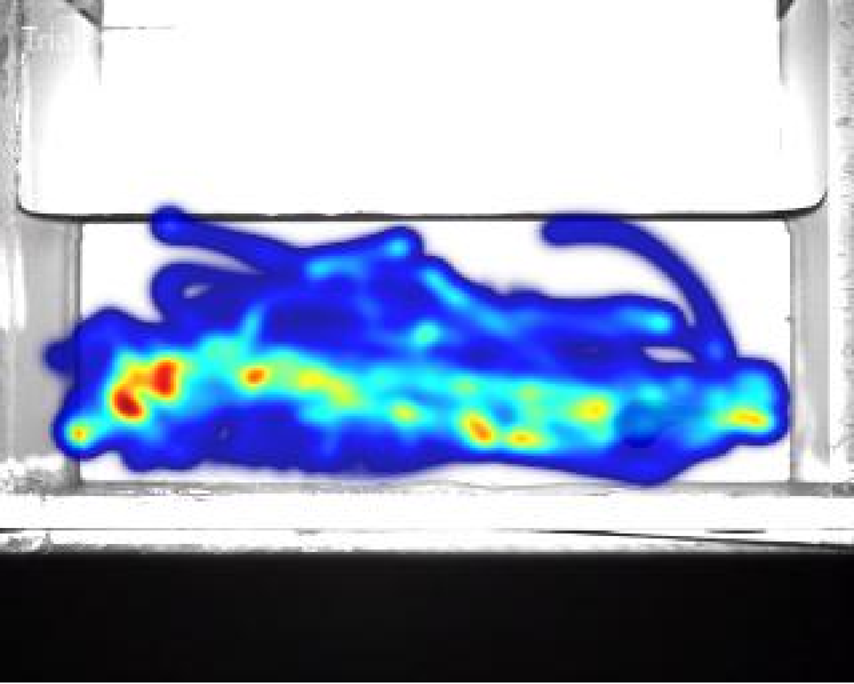

Trial 105

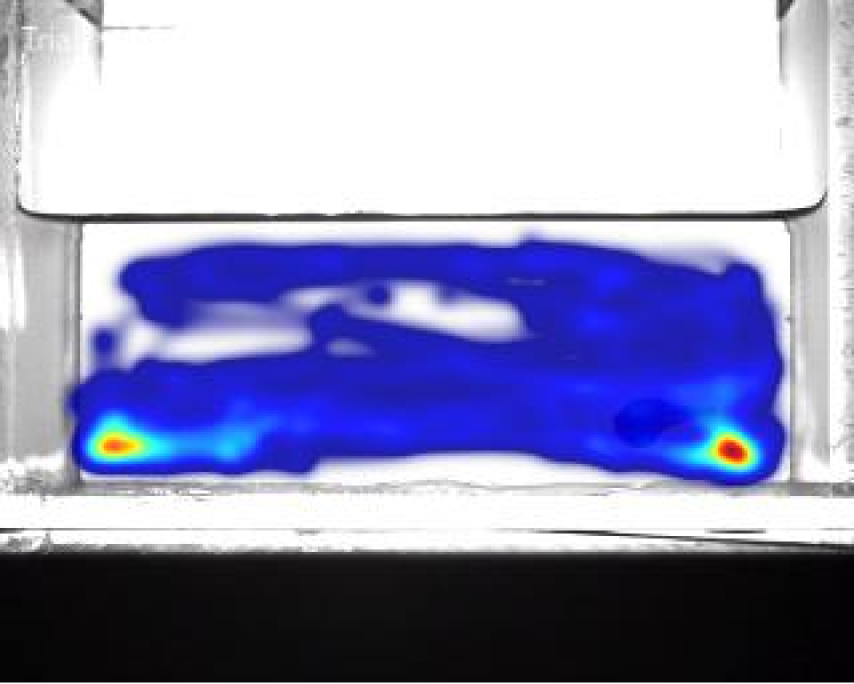

Trial 106

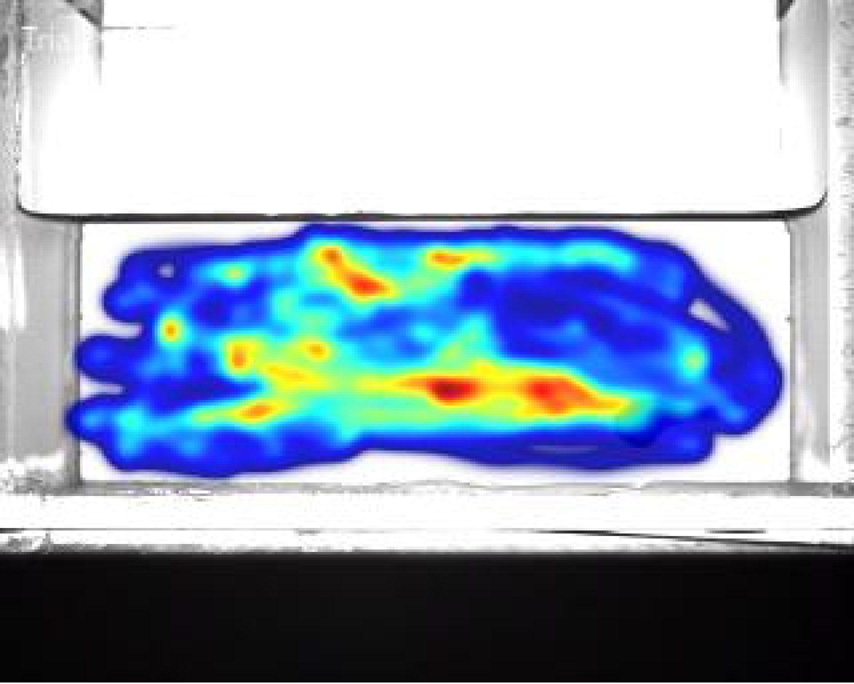

Trial 107

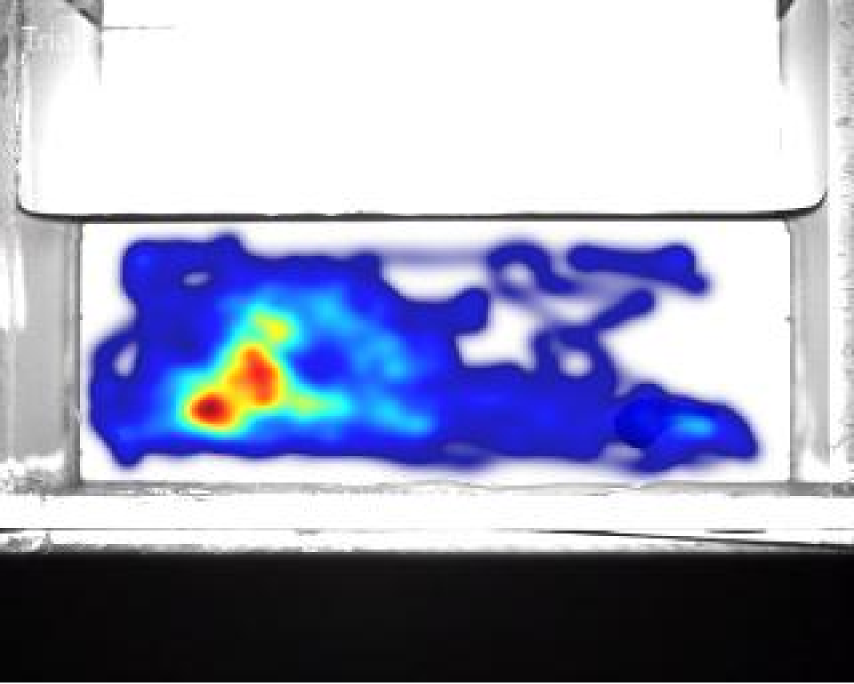

Trial 108

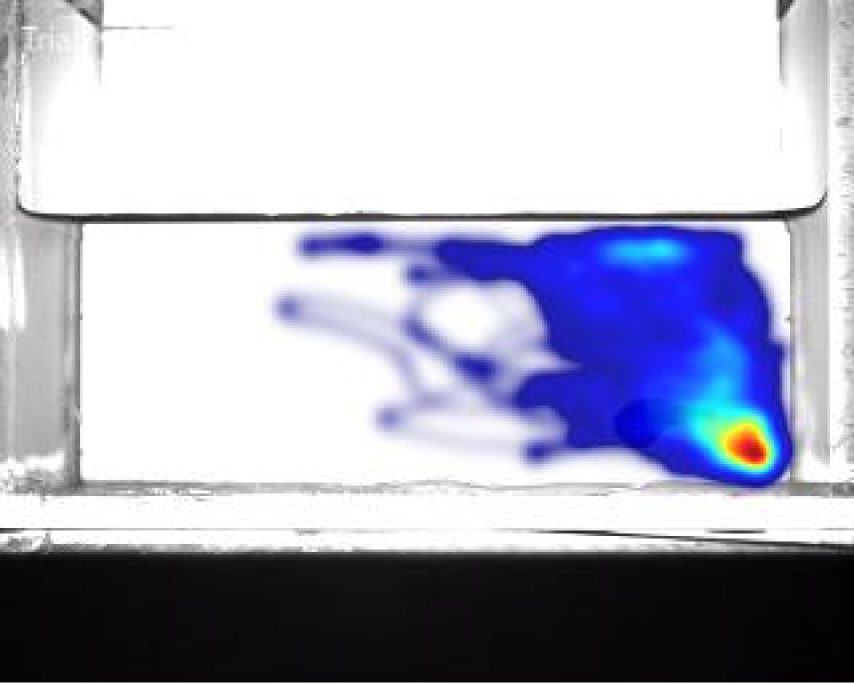

Trial 109

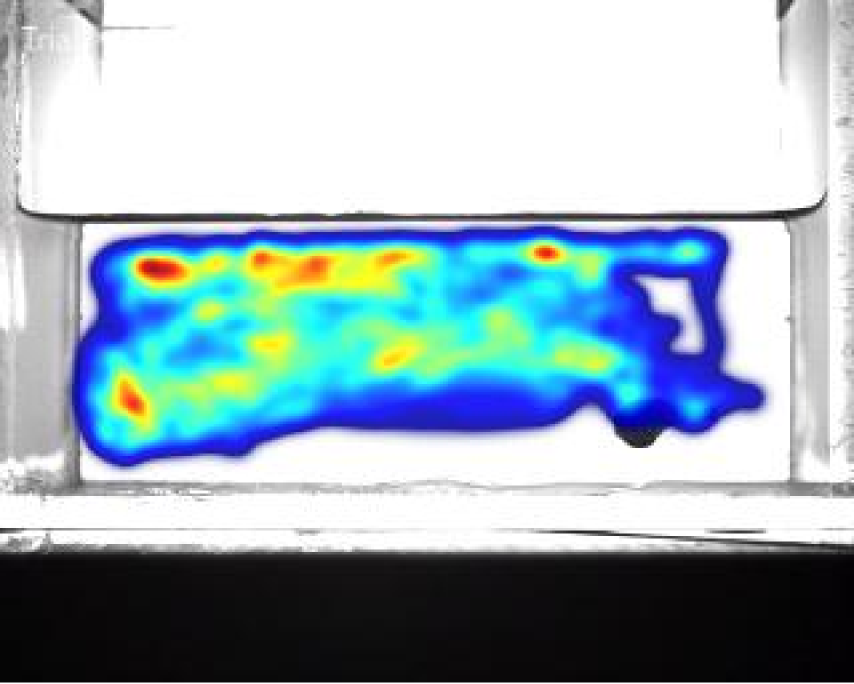

Trial 110

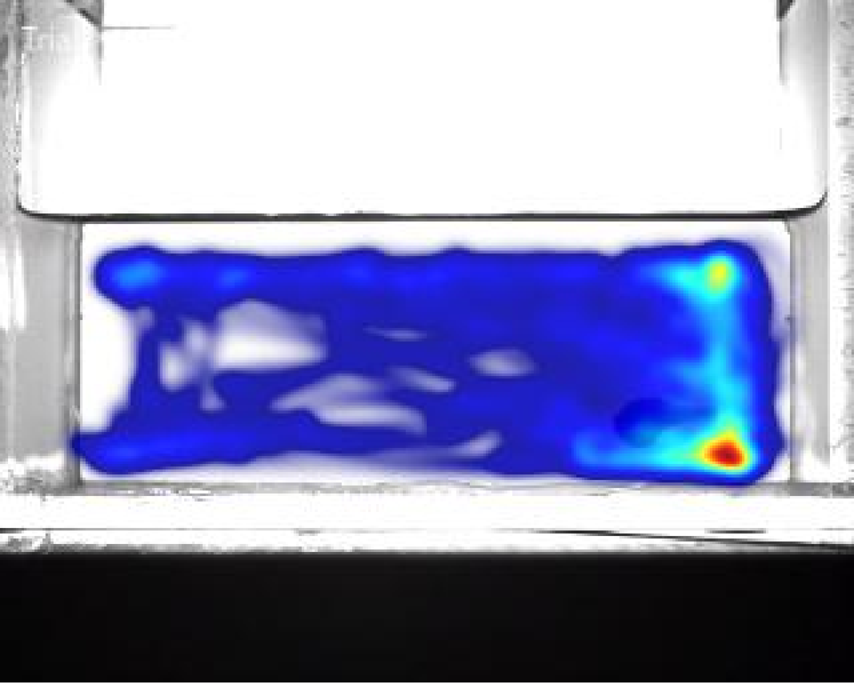

Trial 111

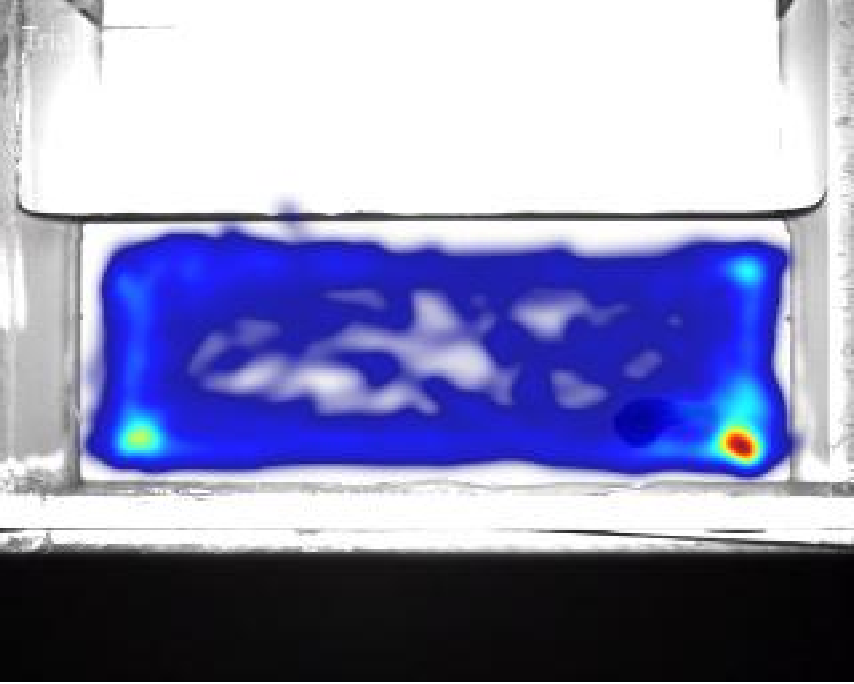

Trial 112

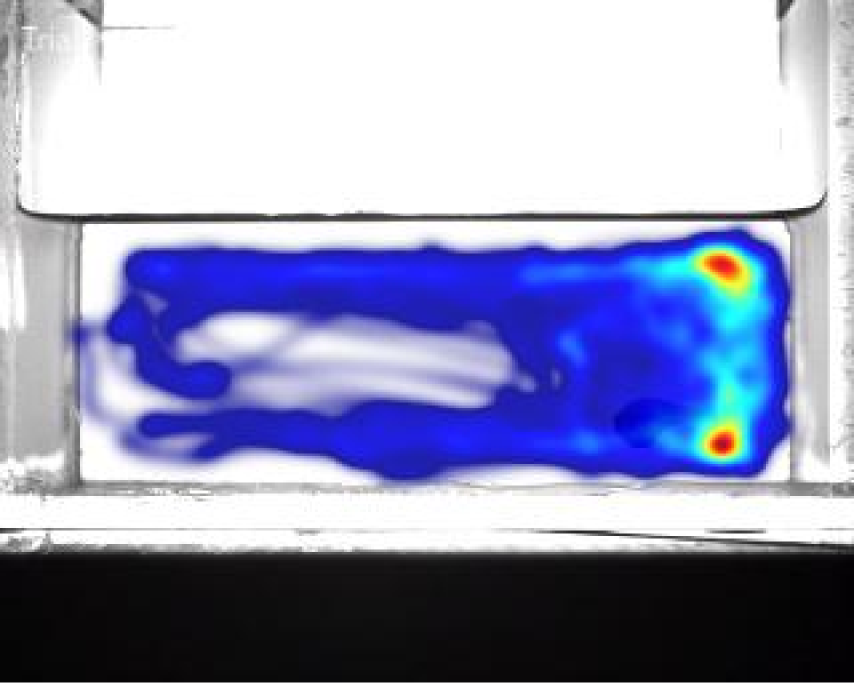

Trial 113

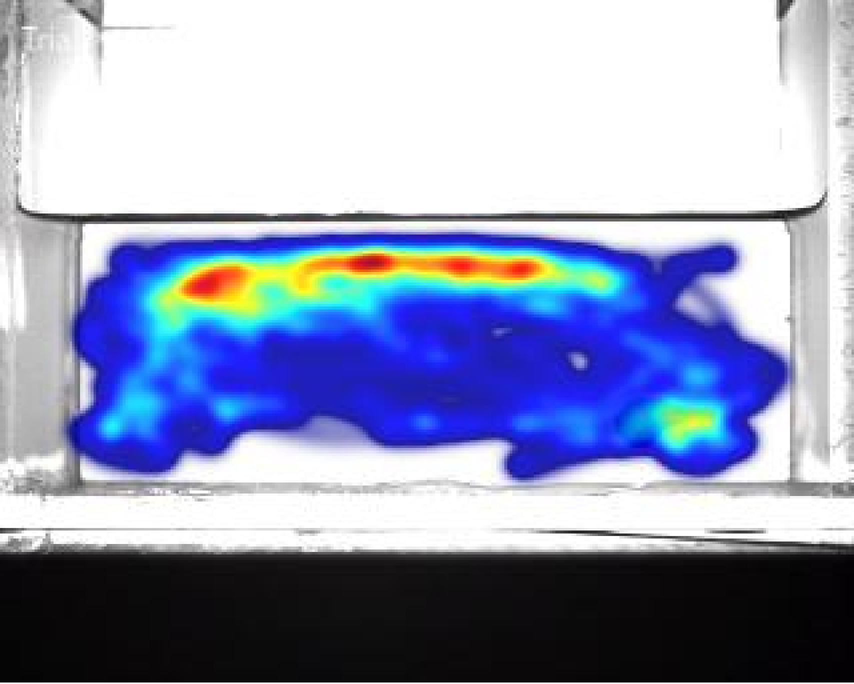

Trial 114

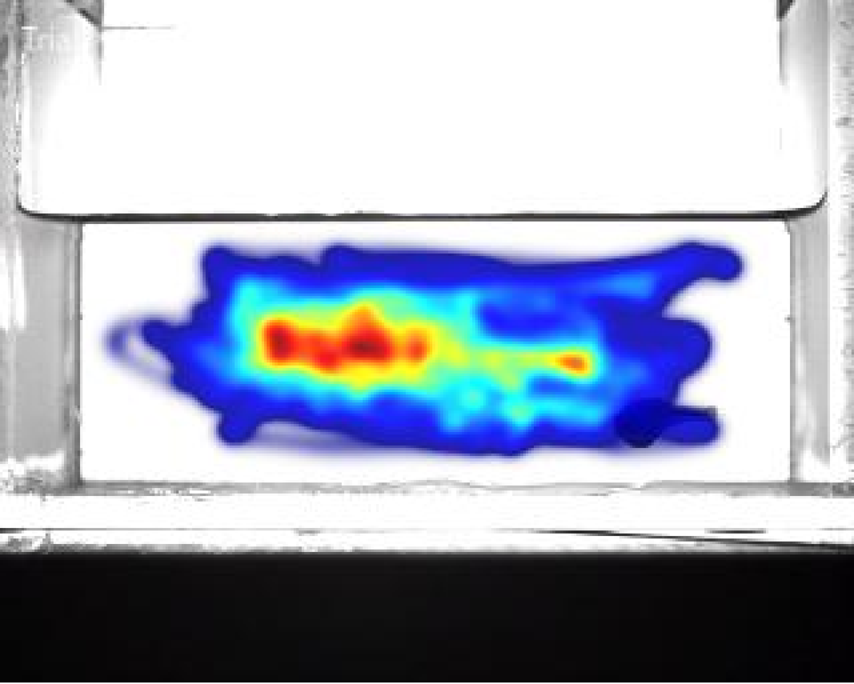

Trial 115

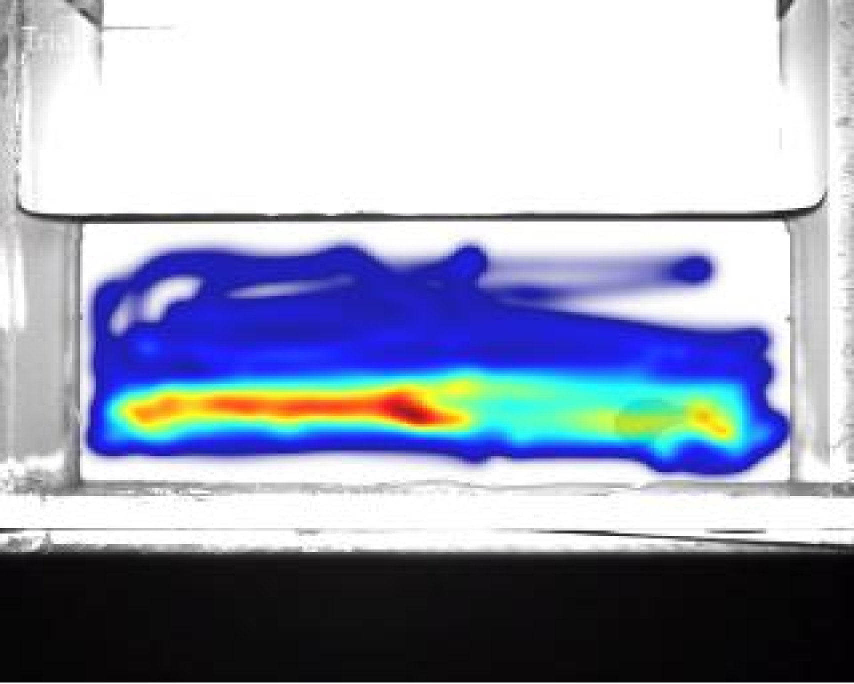

Trial 116

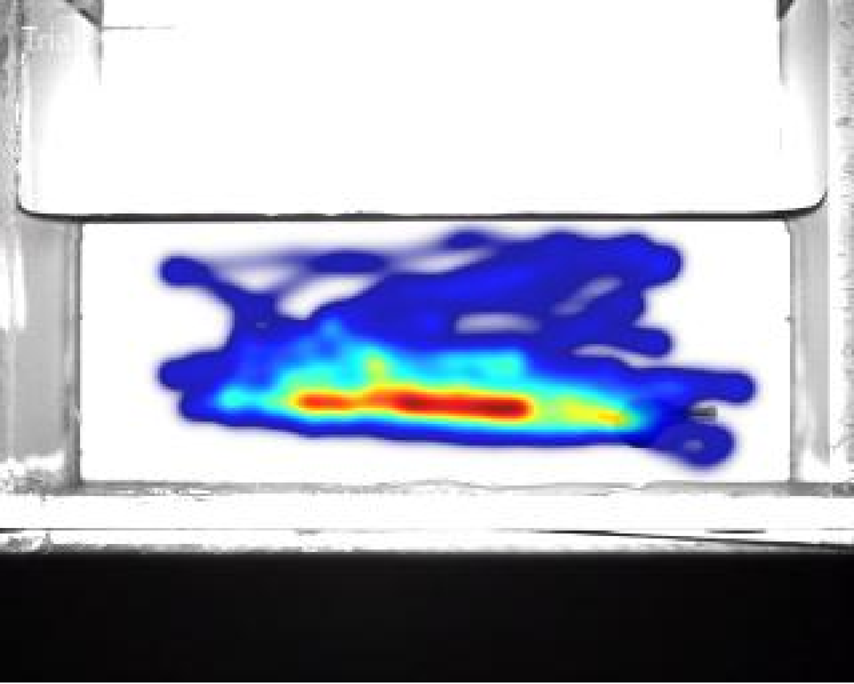

Trial 117

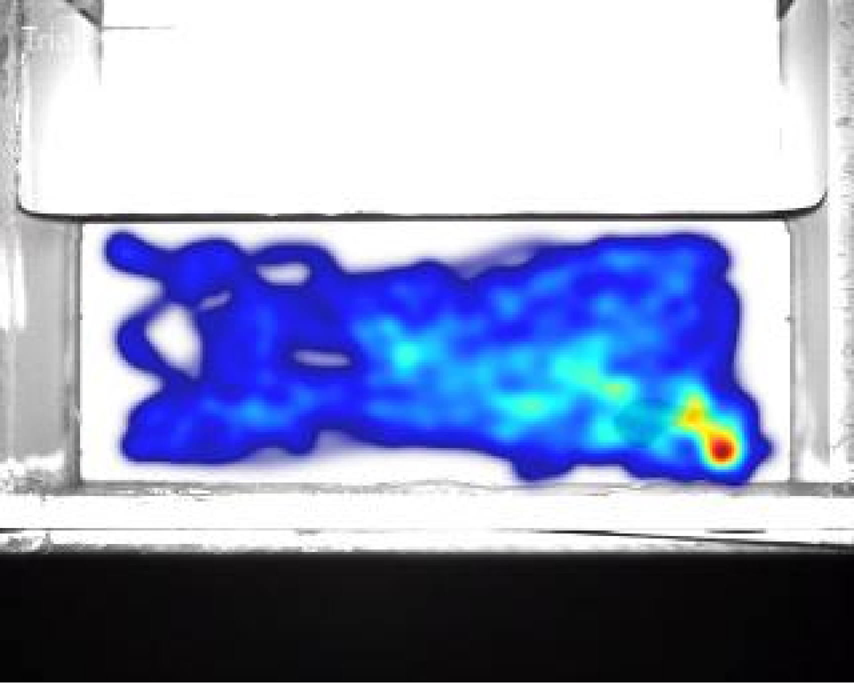

Trial 118

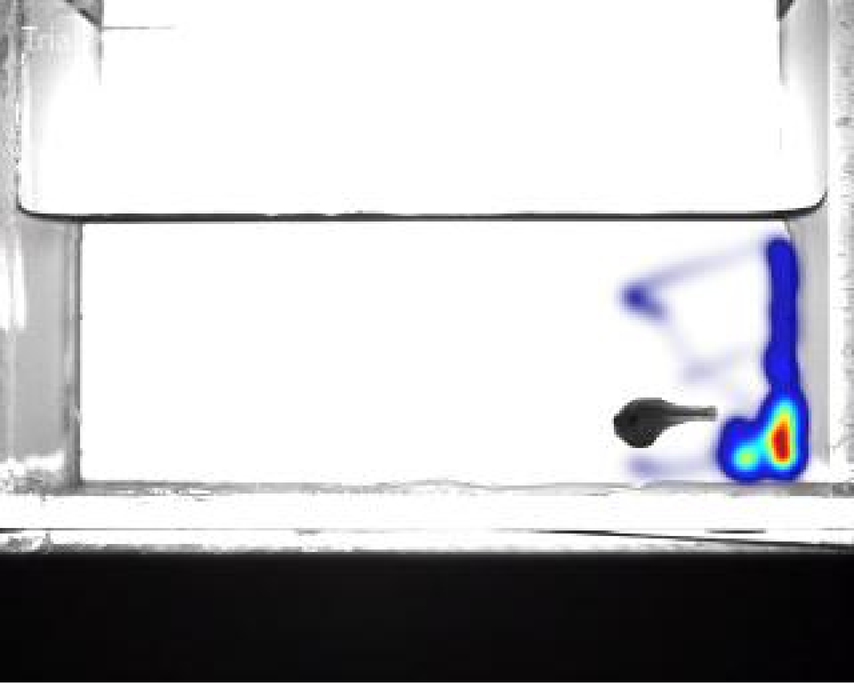

Trial 119

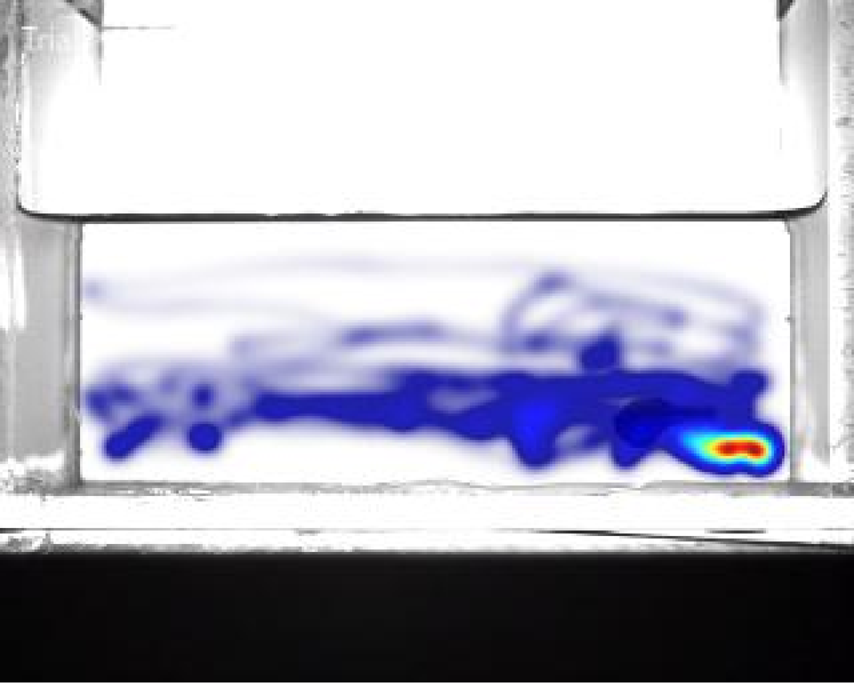

Trial 120

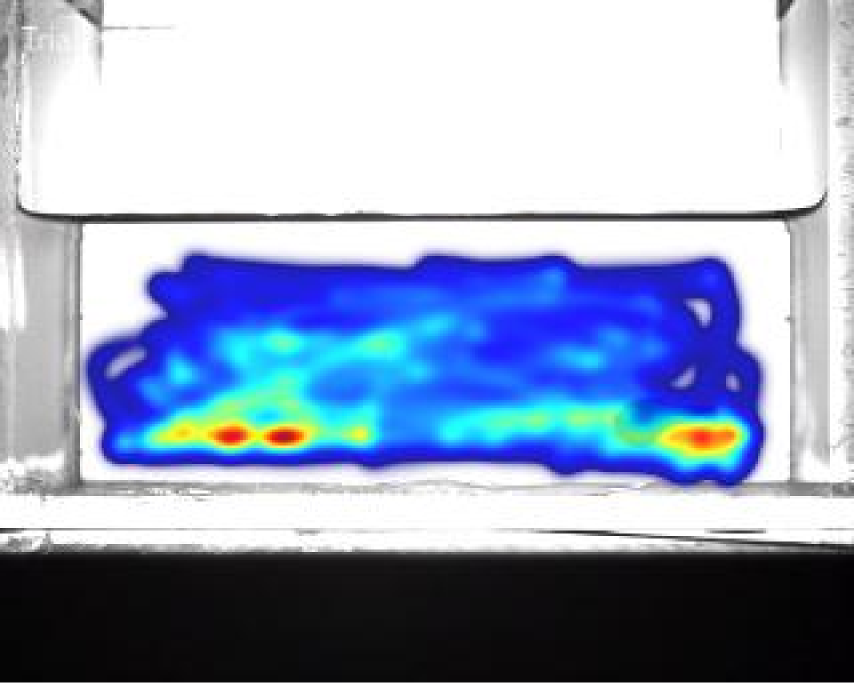

Trial 121

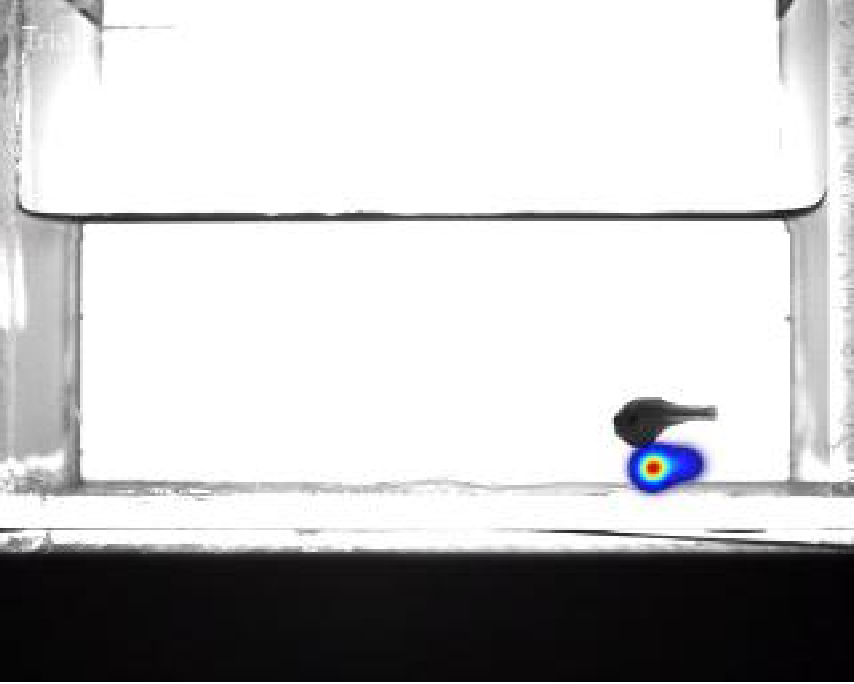

Trial 122

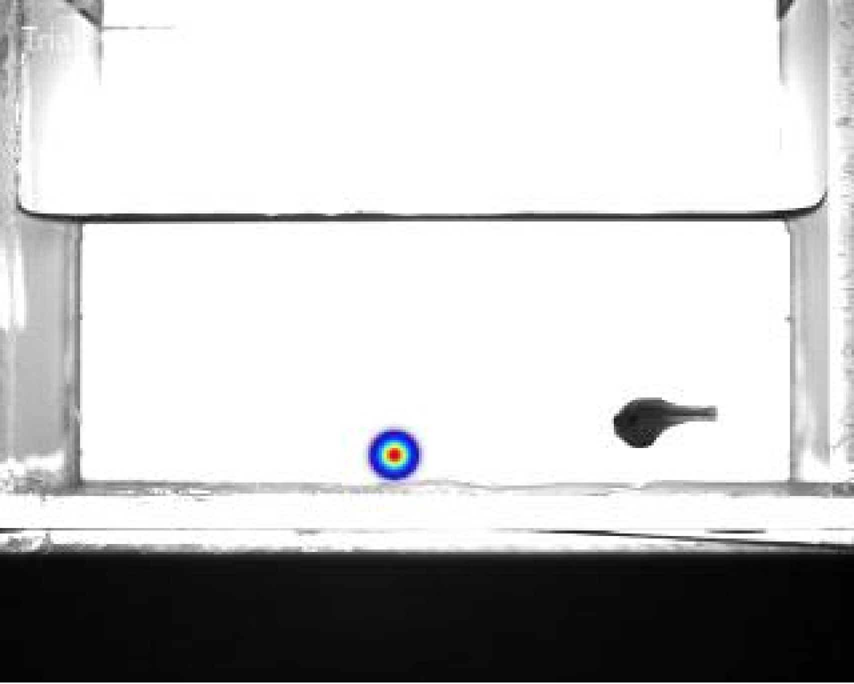

Trial 123

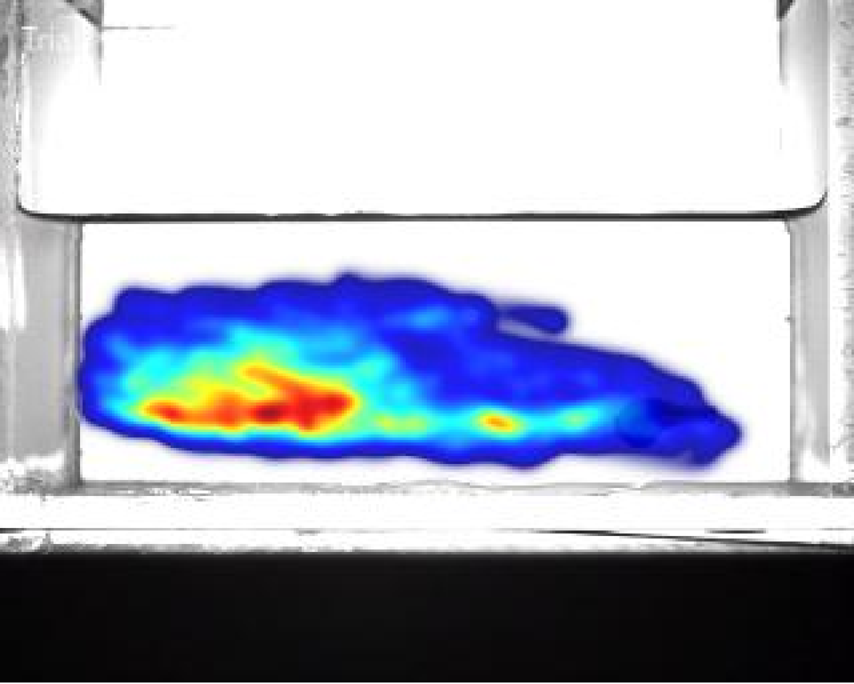

Trial 124

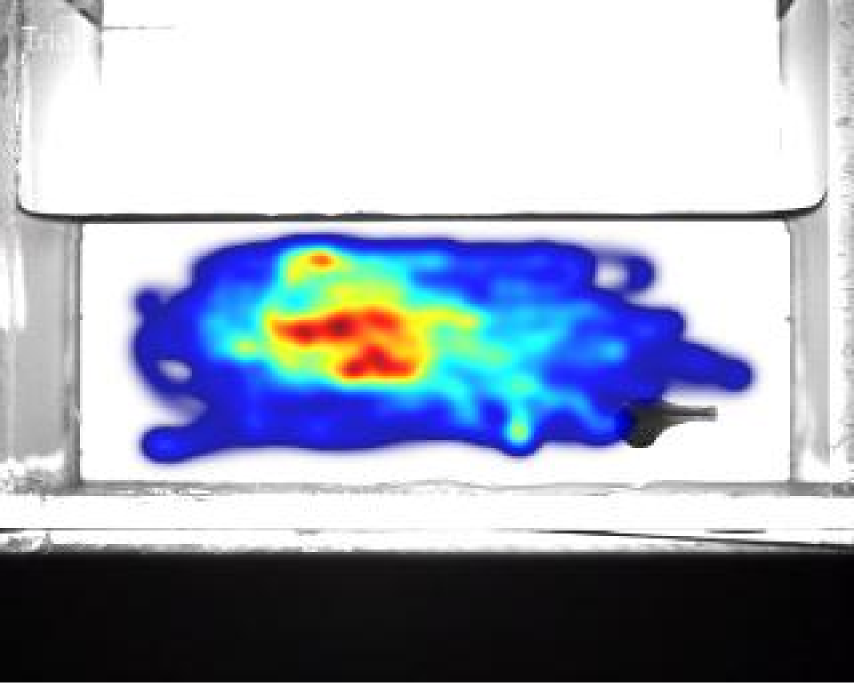

Trial 125

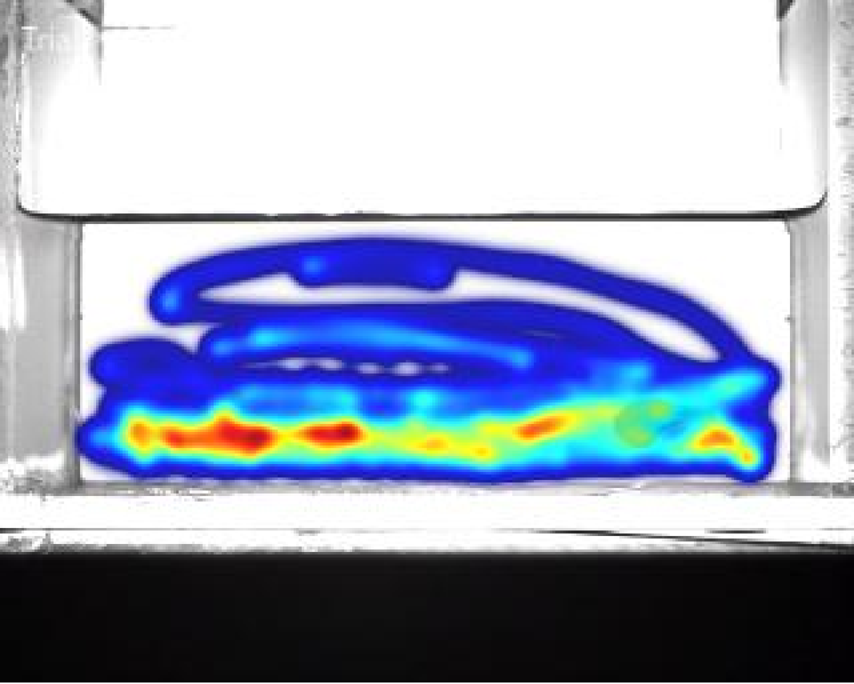

Trial 126

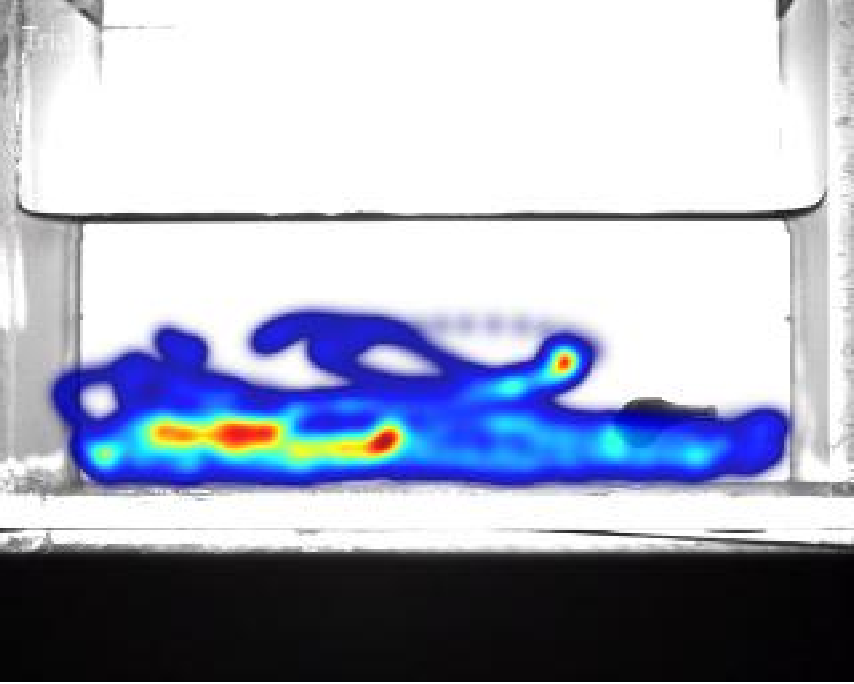

Trial 127

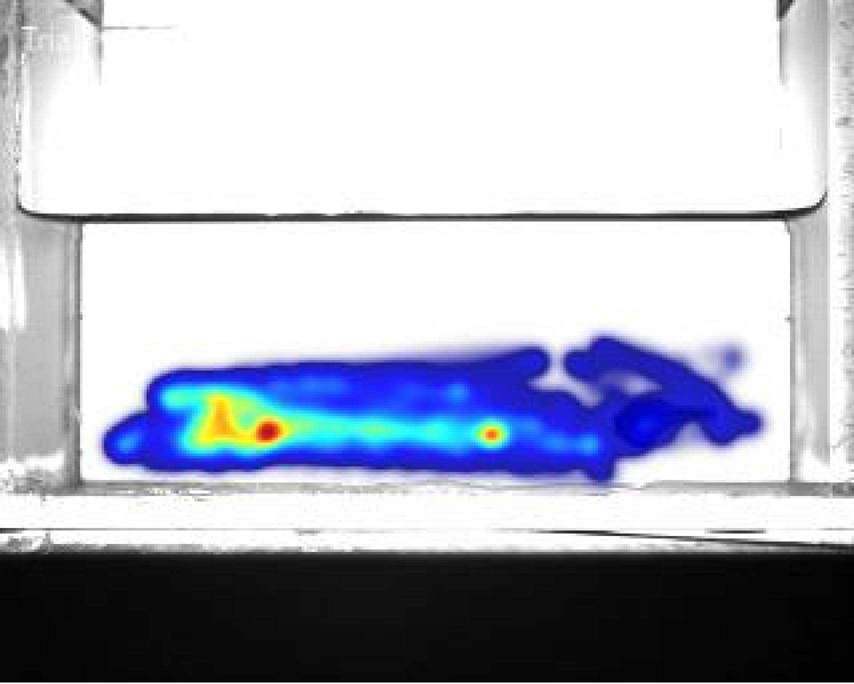

Trial 128

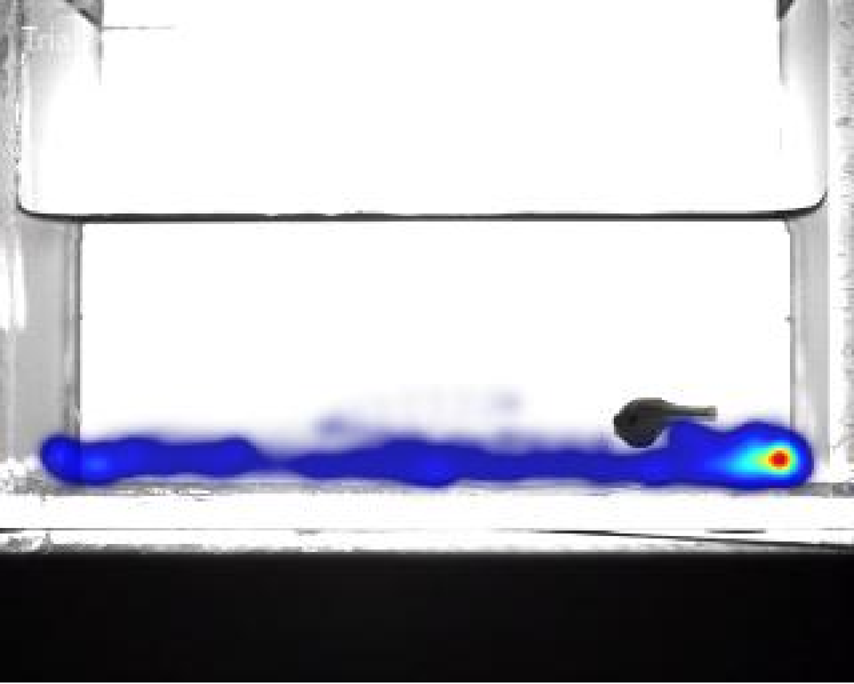

Trial 129

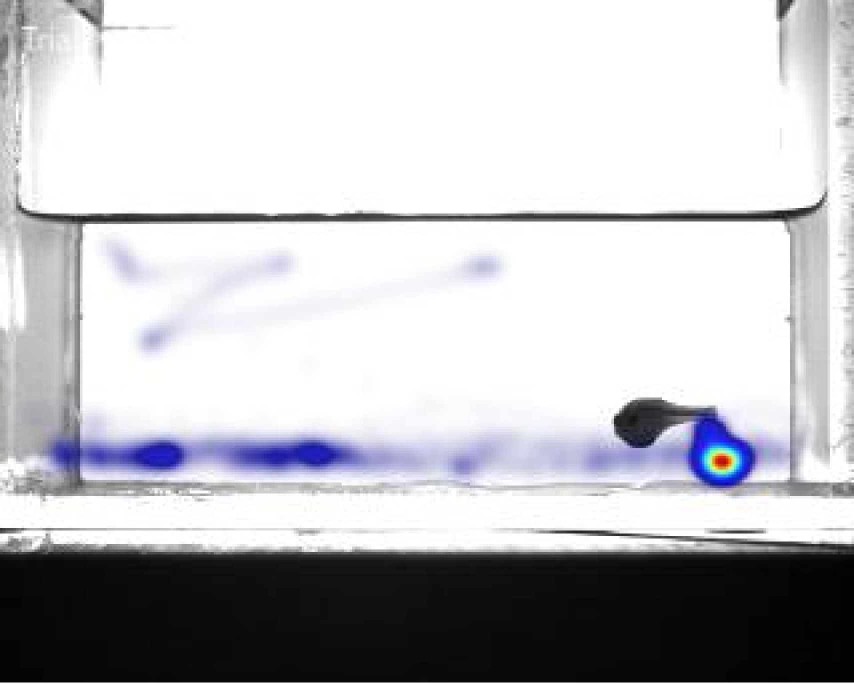

Trial 130

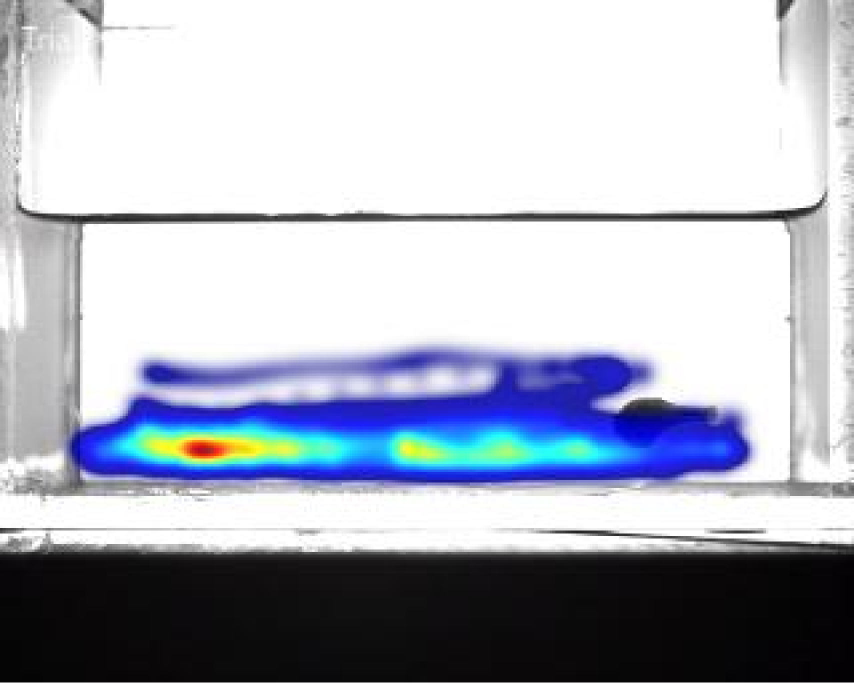

Trial 131

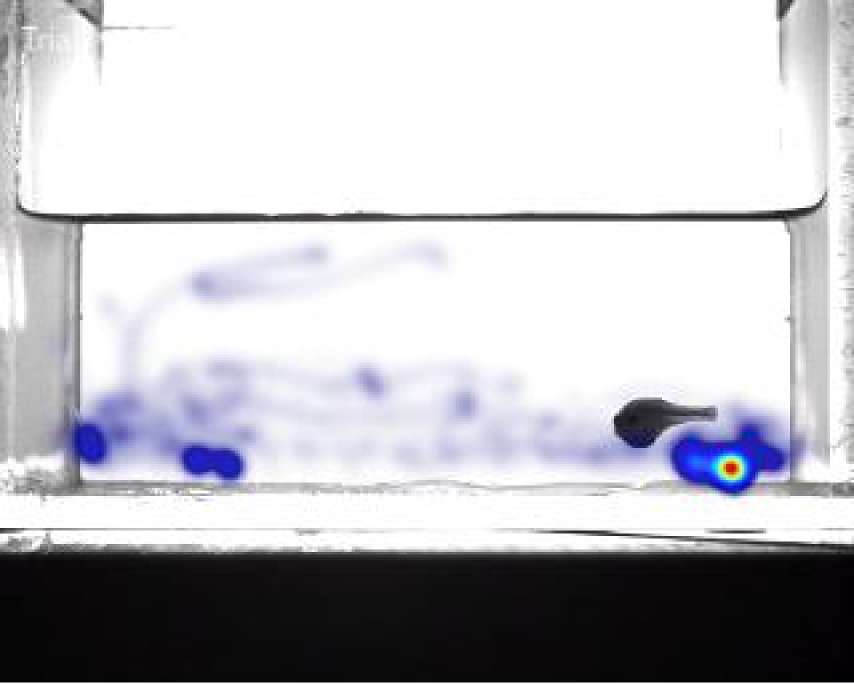

Trial 132

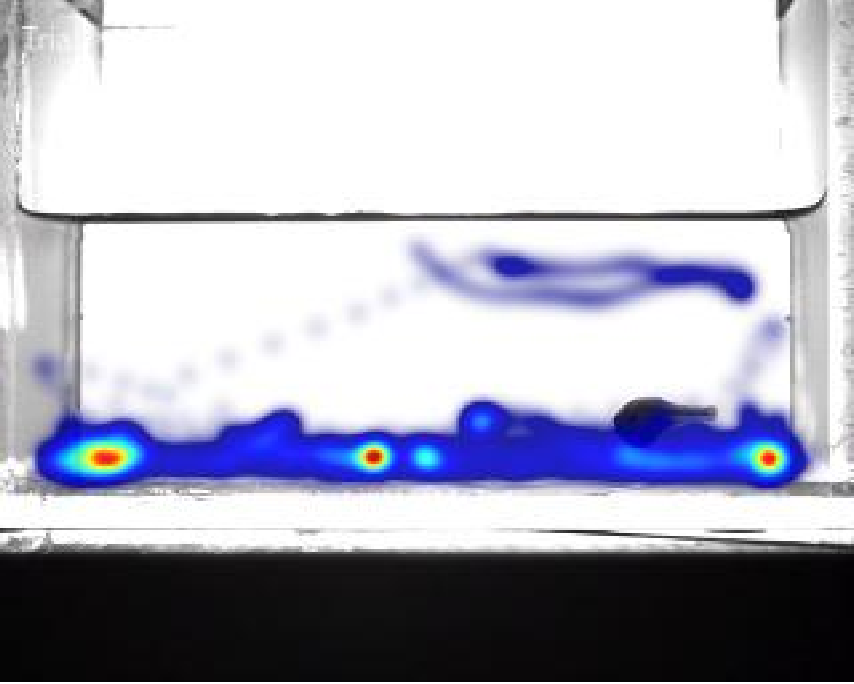

Trial 133

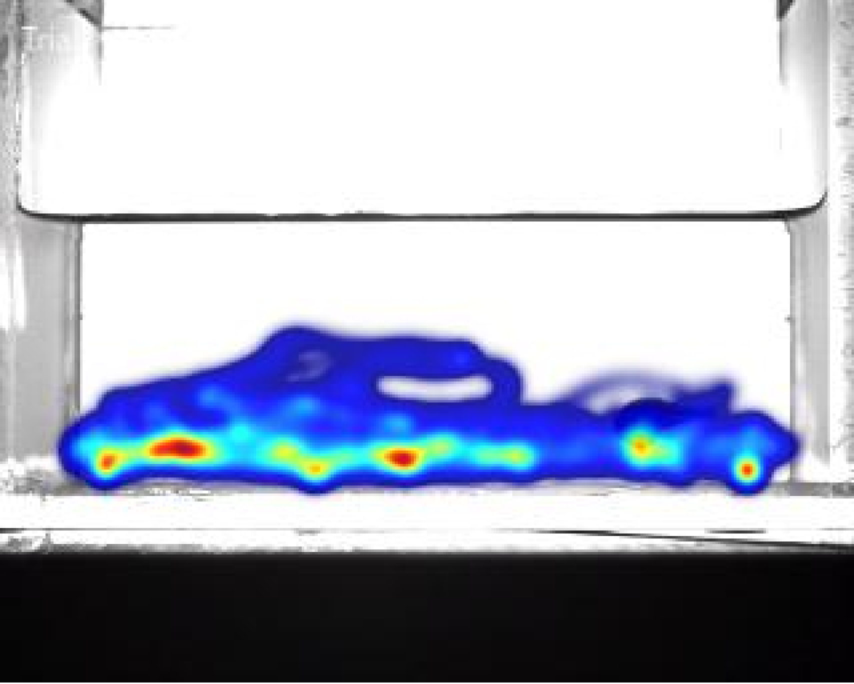

Trial 134

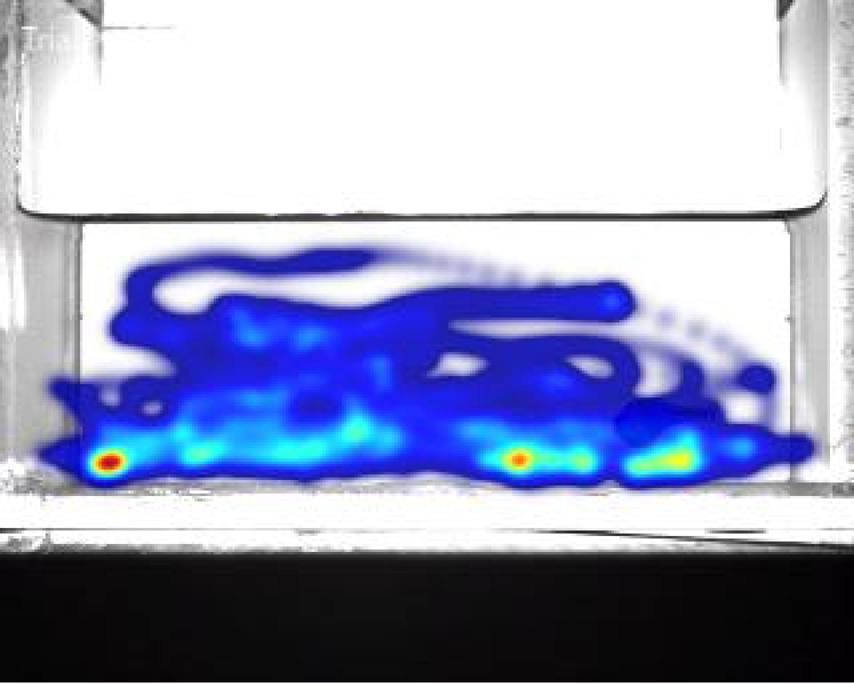

Trial 135

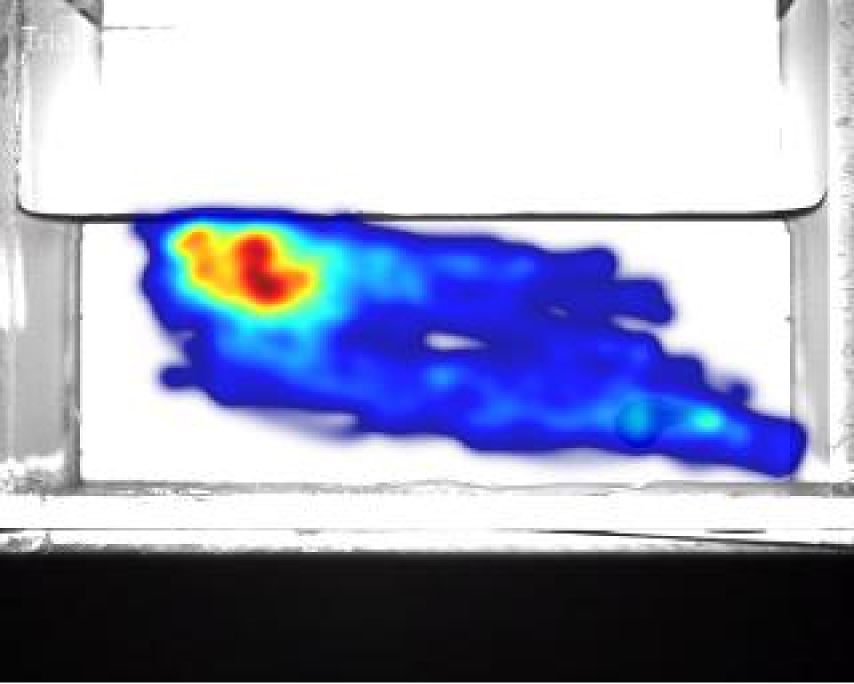

Trial 136

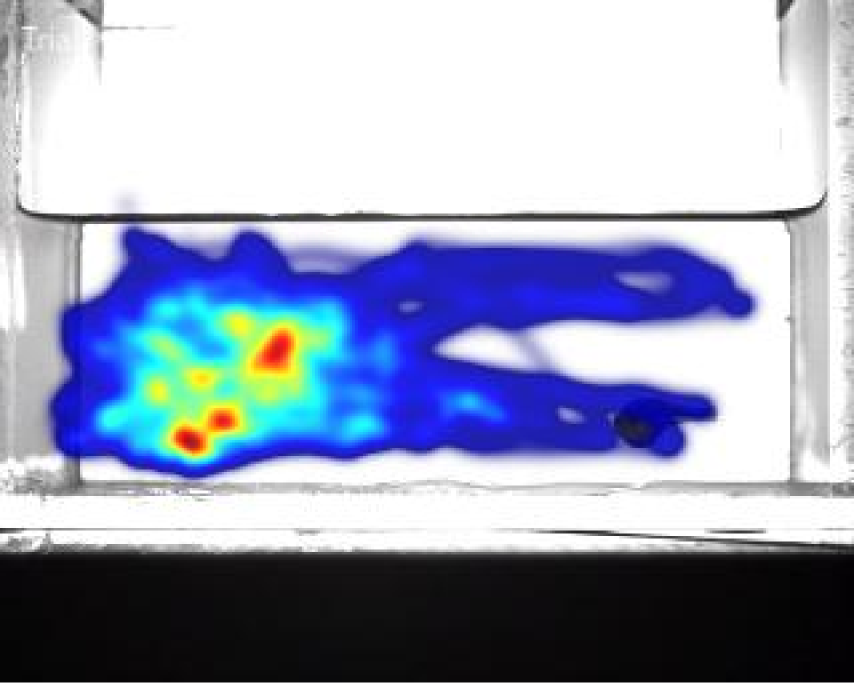

Trial 137

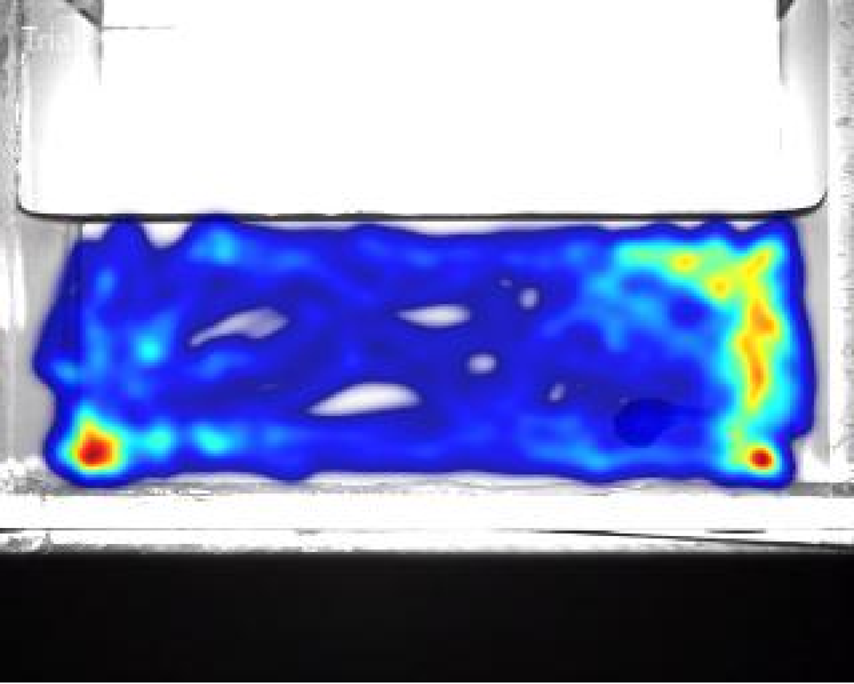

Trial 138

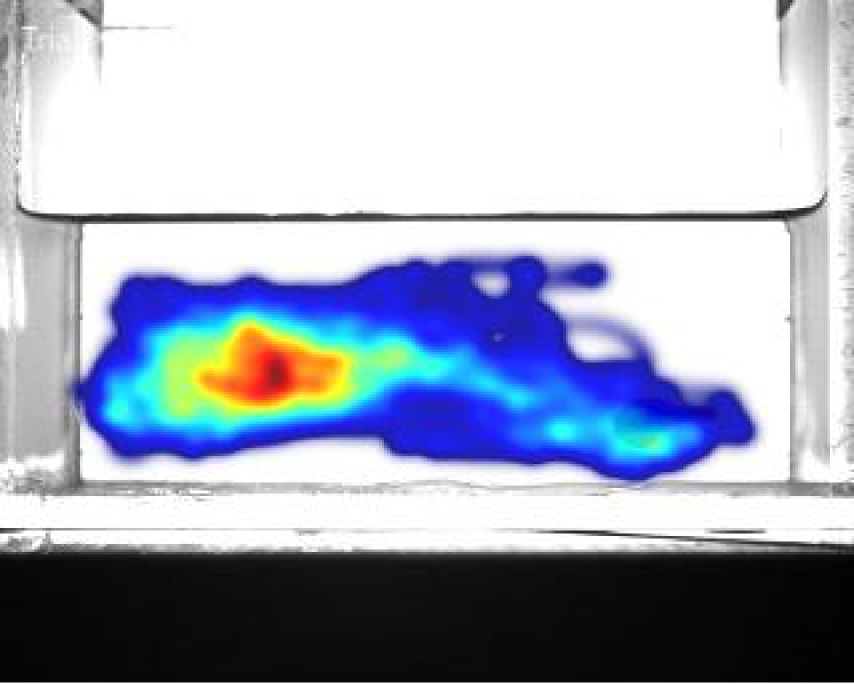

Trial 139

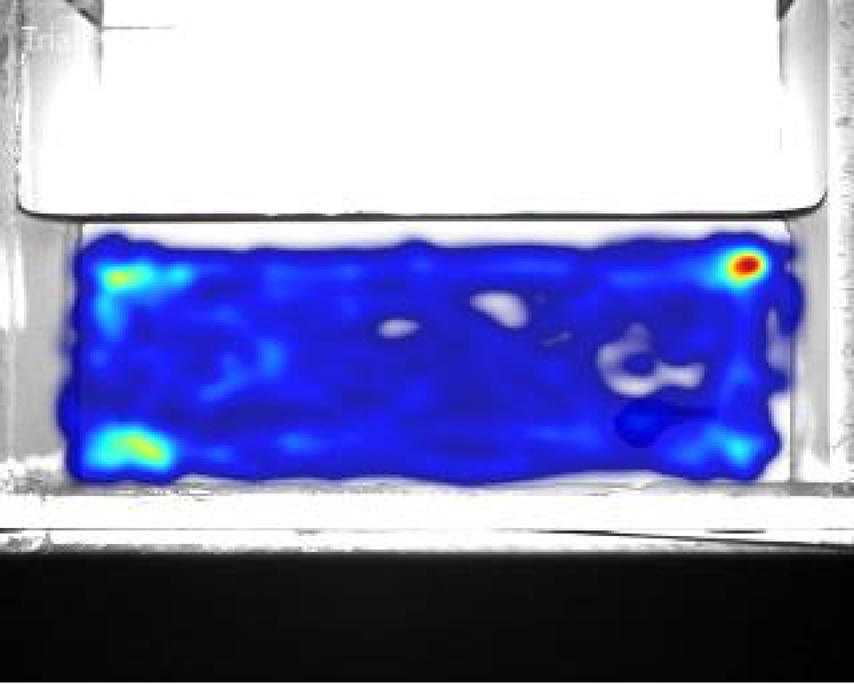

Trial 140

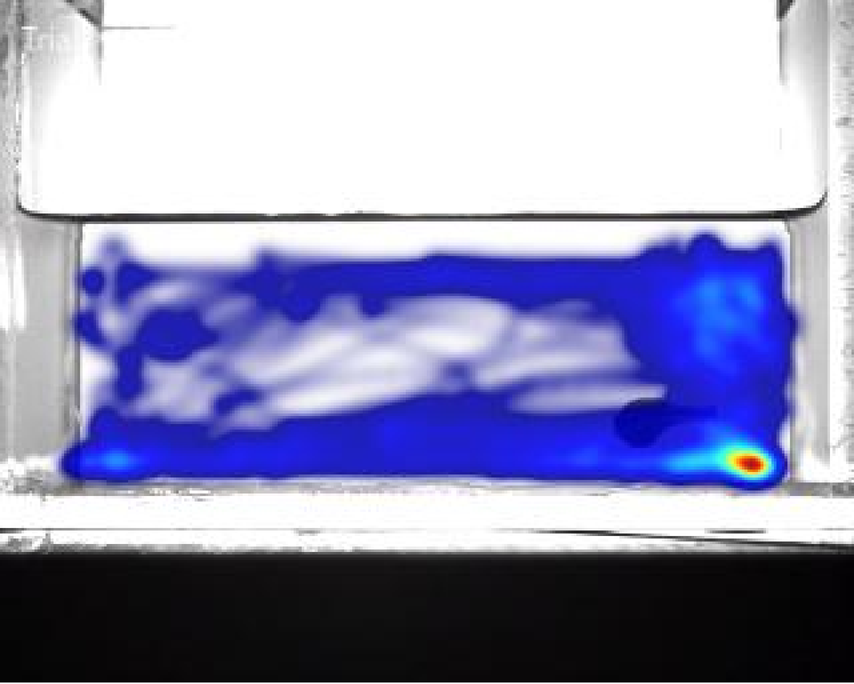

Trial 141

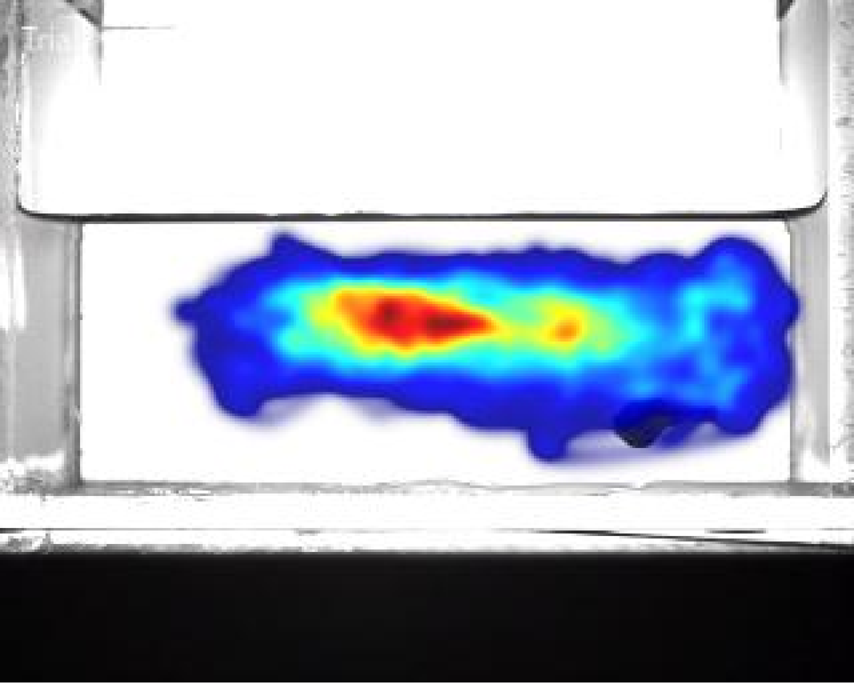

Trial 142

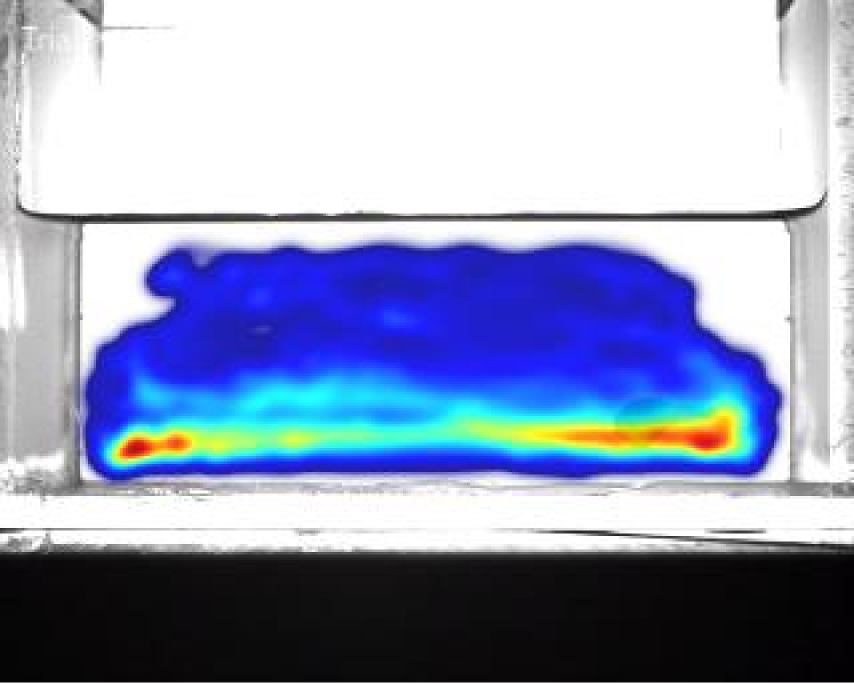

Trial 143

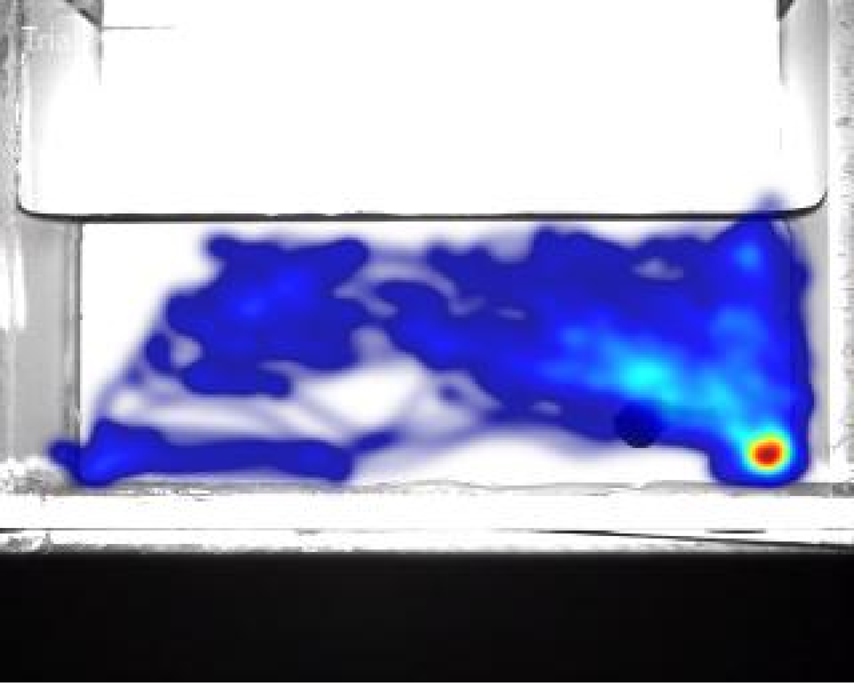

Trial 144

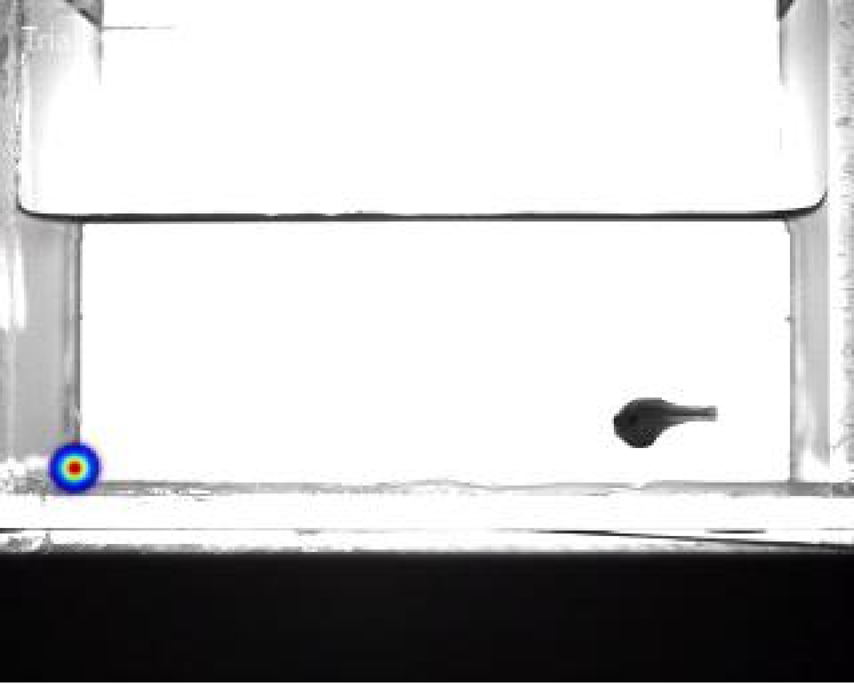

Trial 145

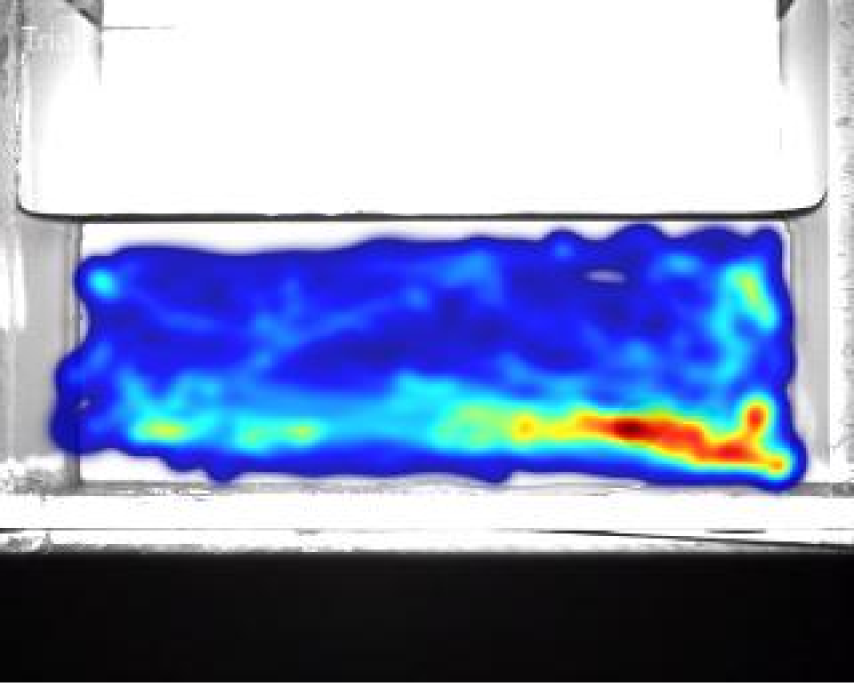

Trial 146

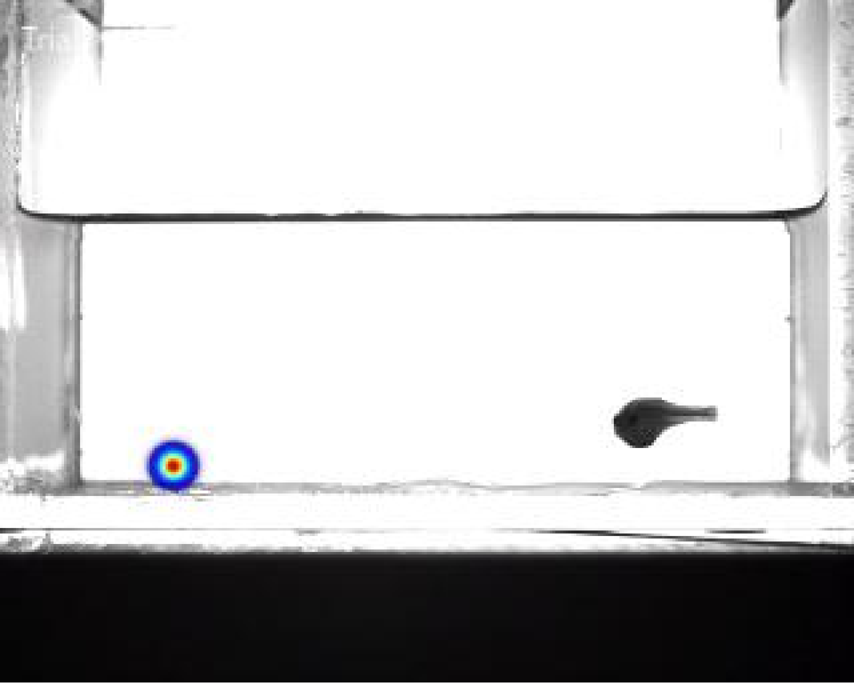

Trial 147

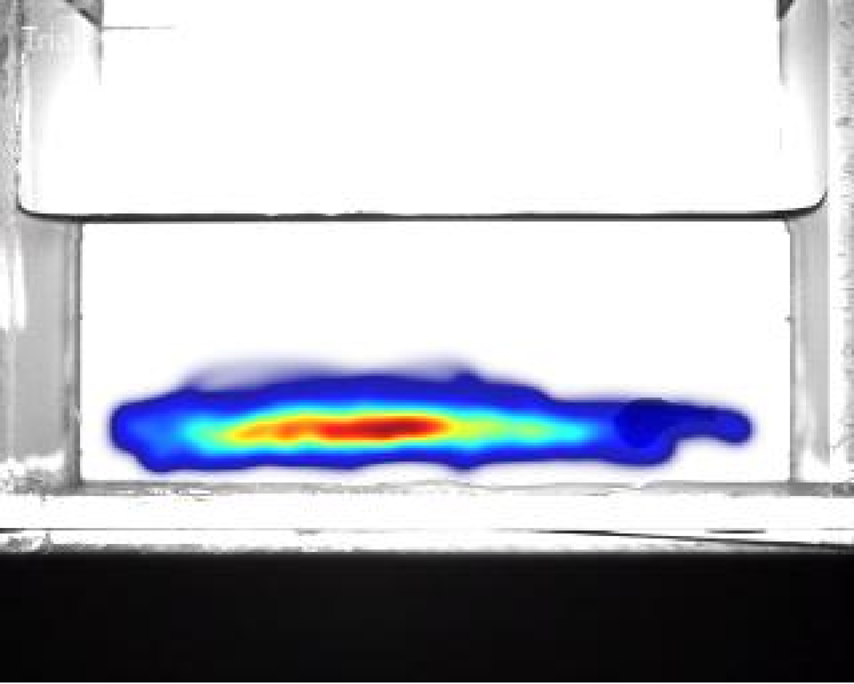

Trial 148

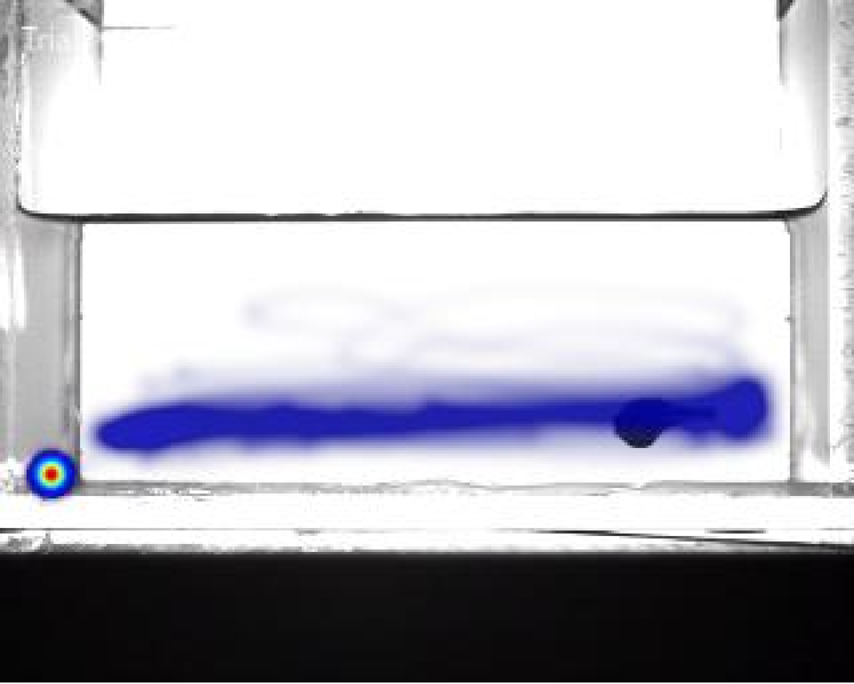

Trial 149

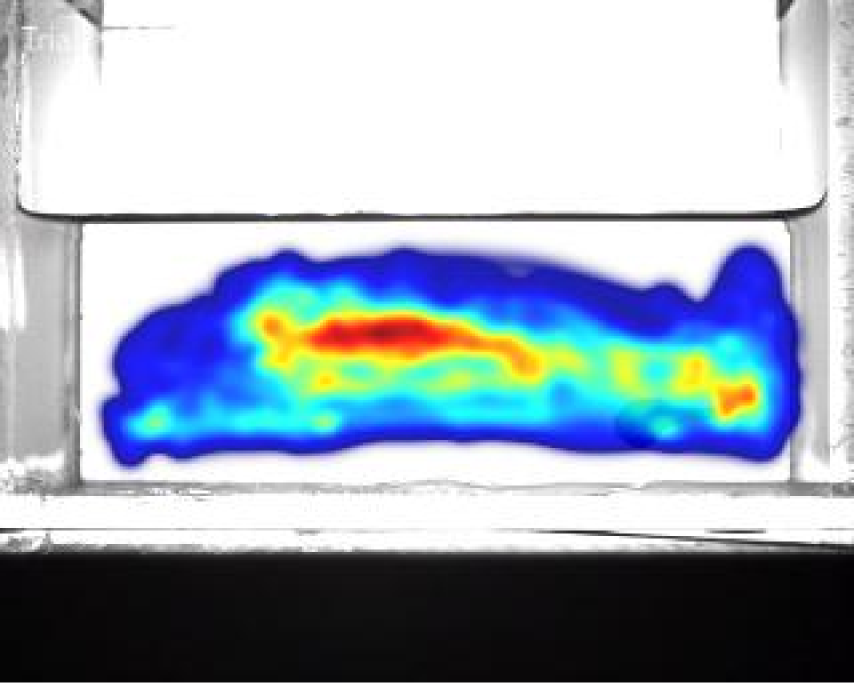

Trial 150

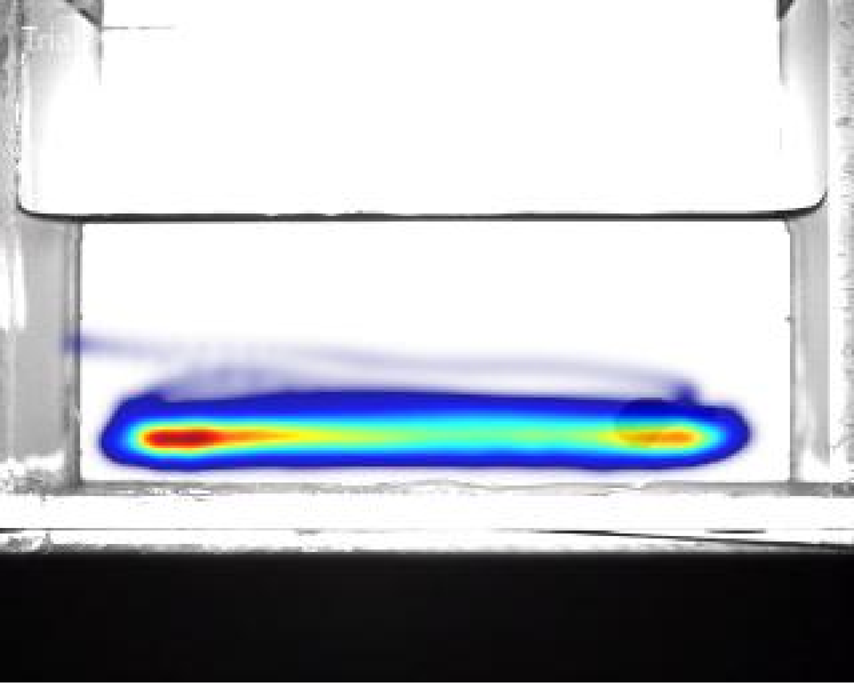

Trial 151

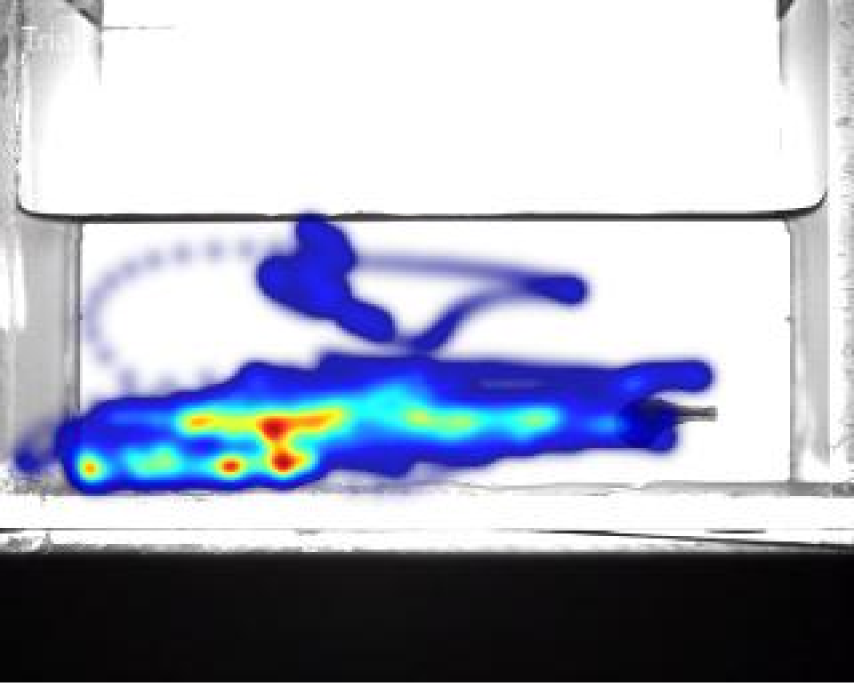

Trial 152

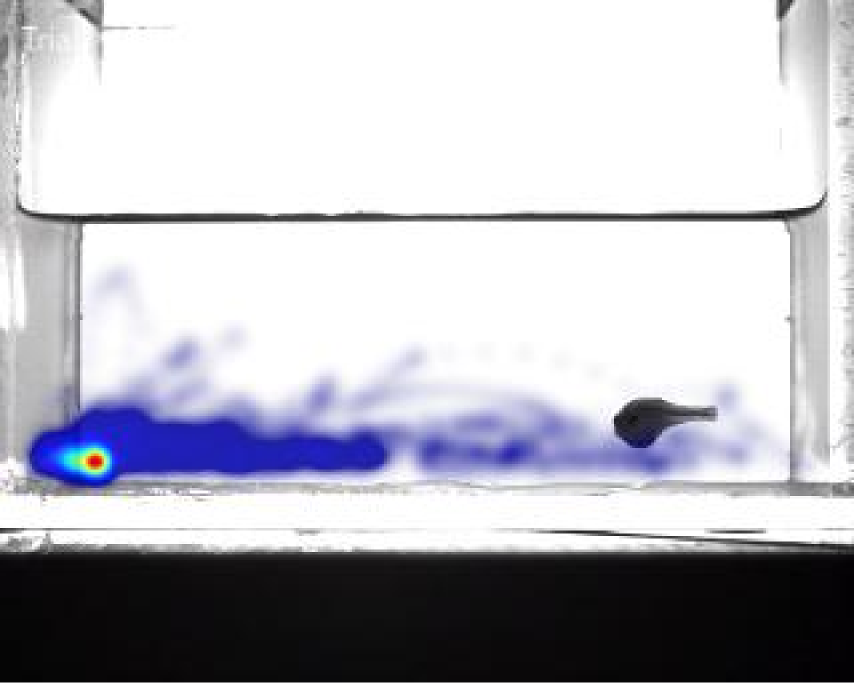

Trial 153

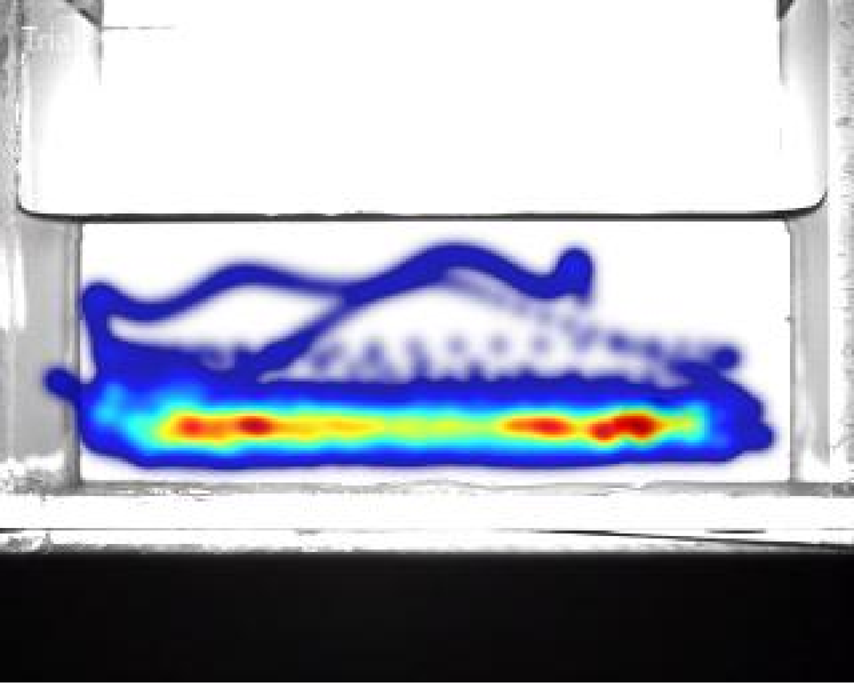

Trial 154

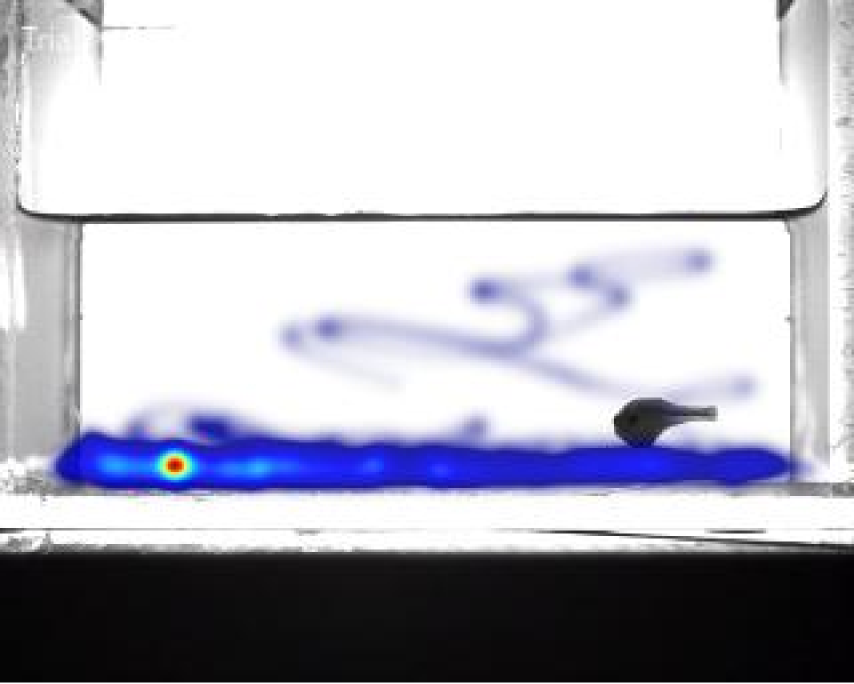

Trial 155

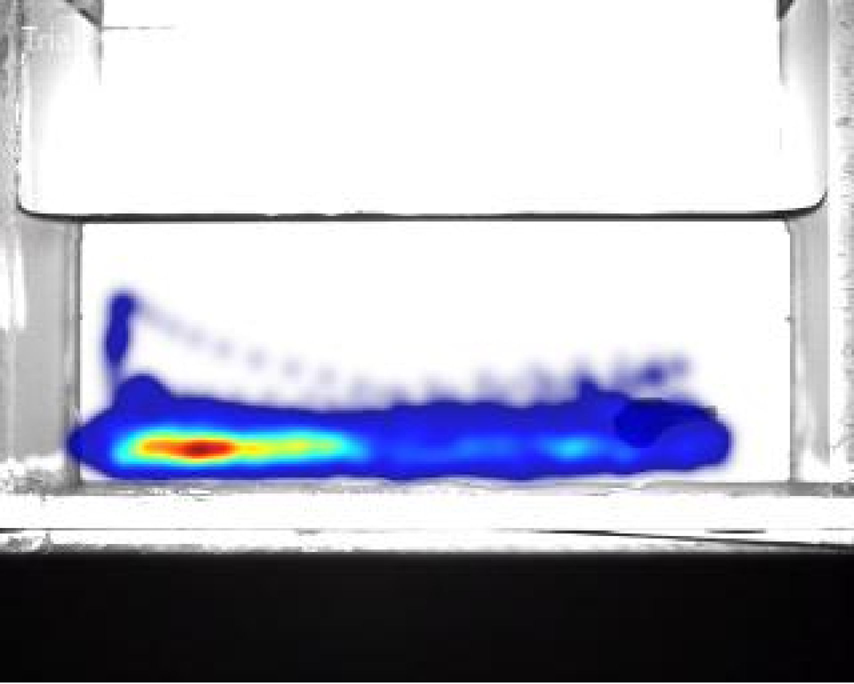

Trial 156

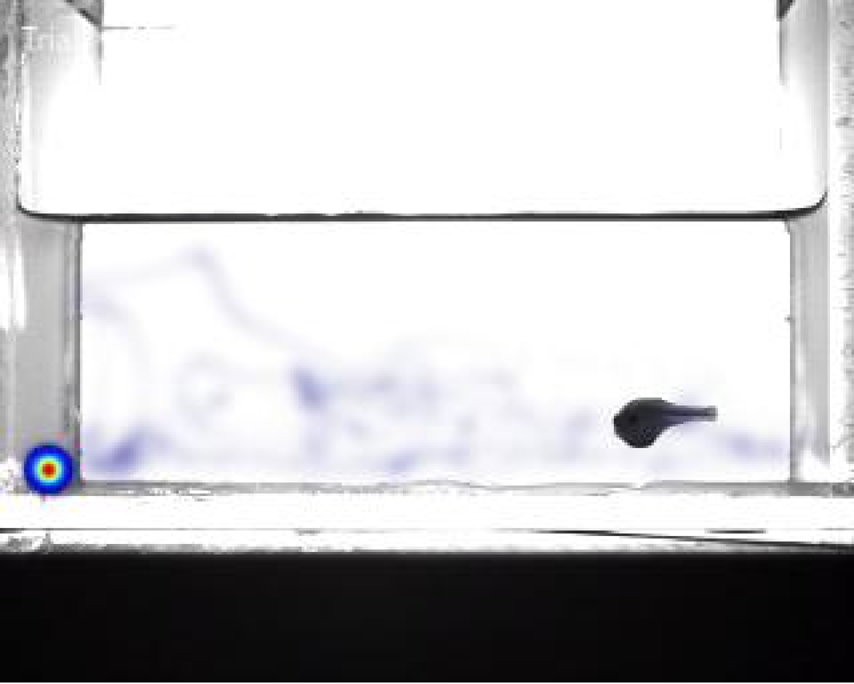

Trial 157

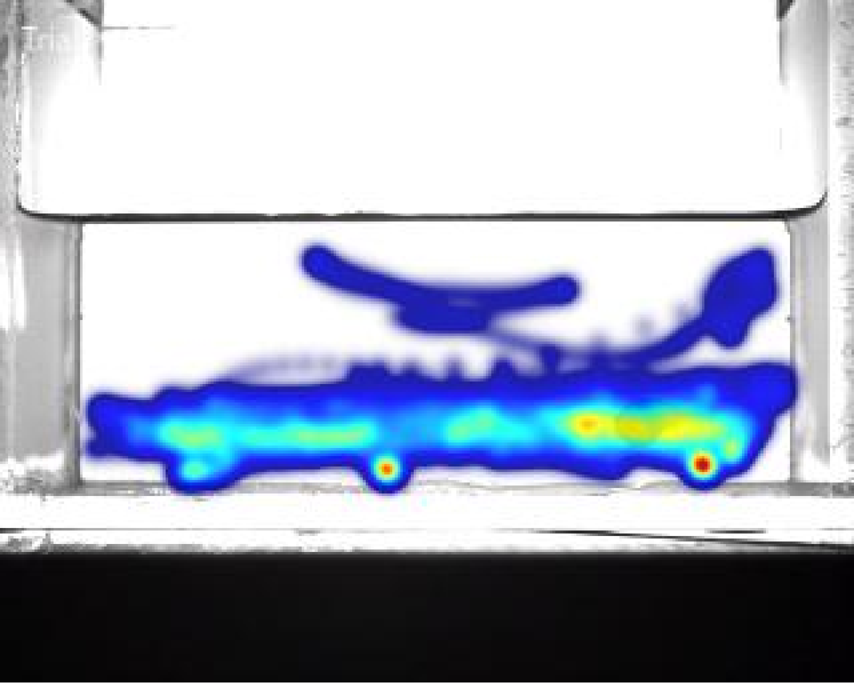

Trial 158

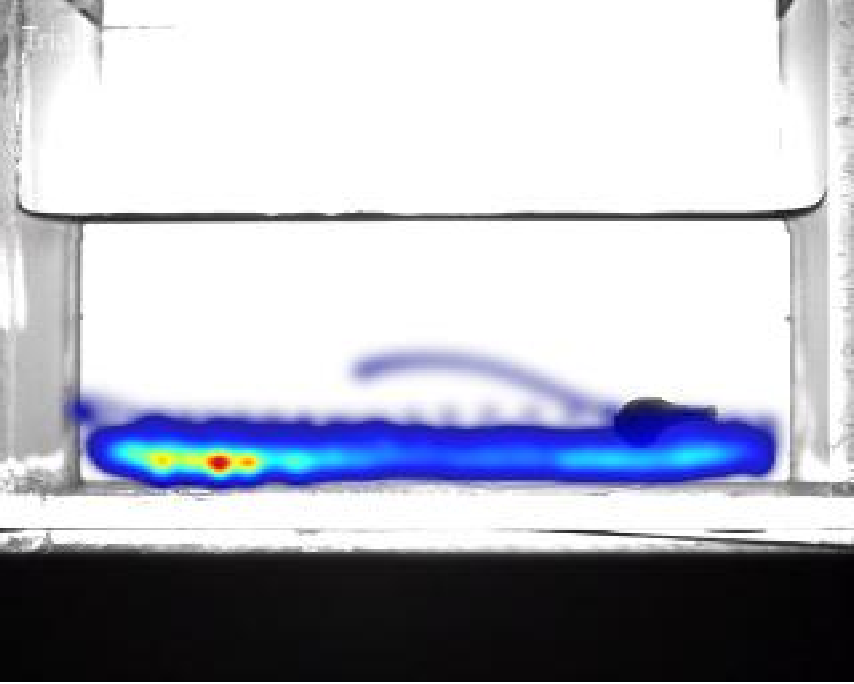

Trial 159

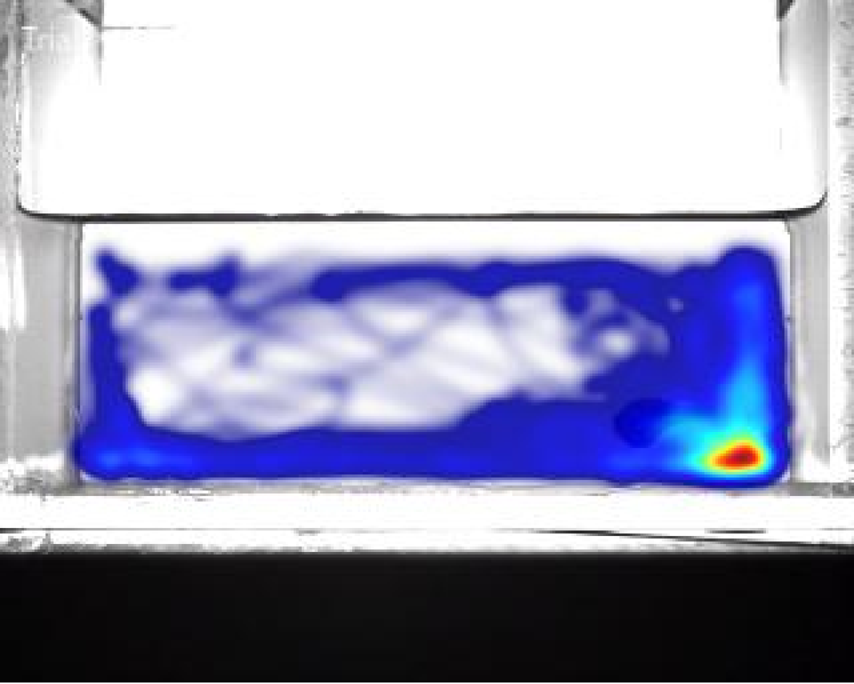

Trial 160

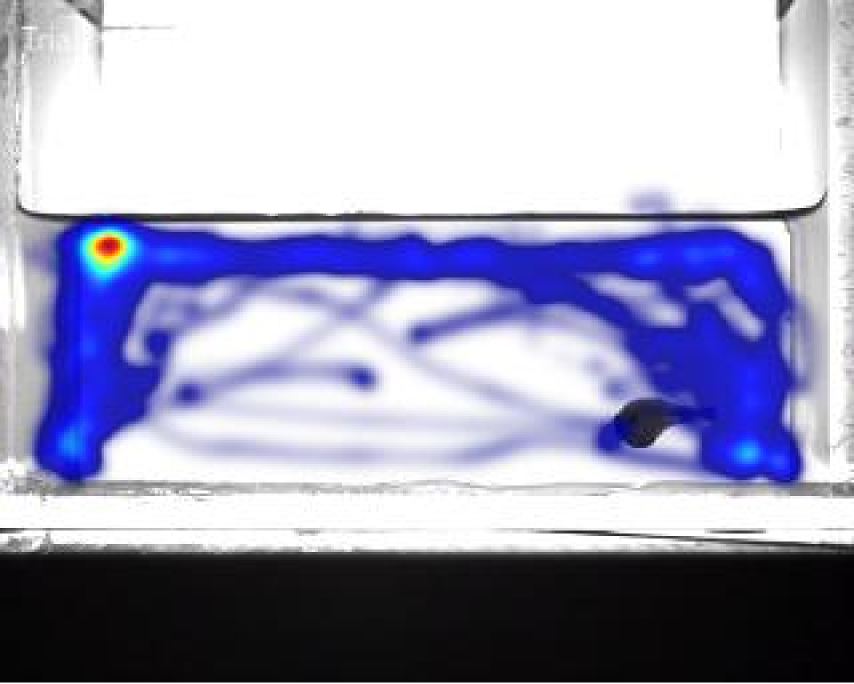

Trial 161

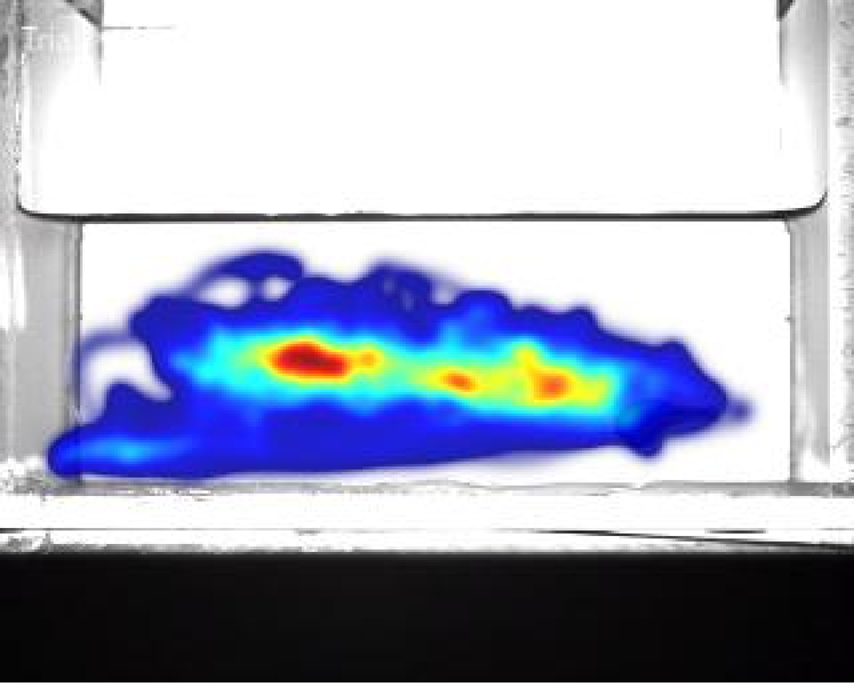

Trial 162

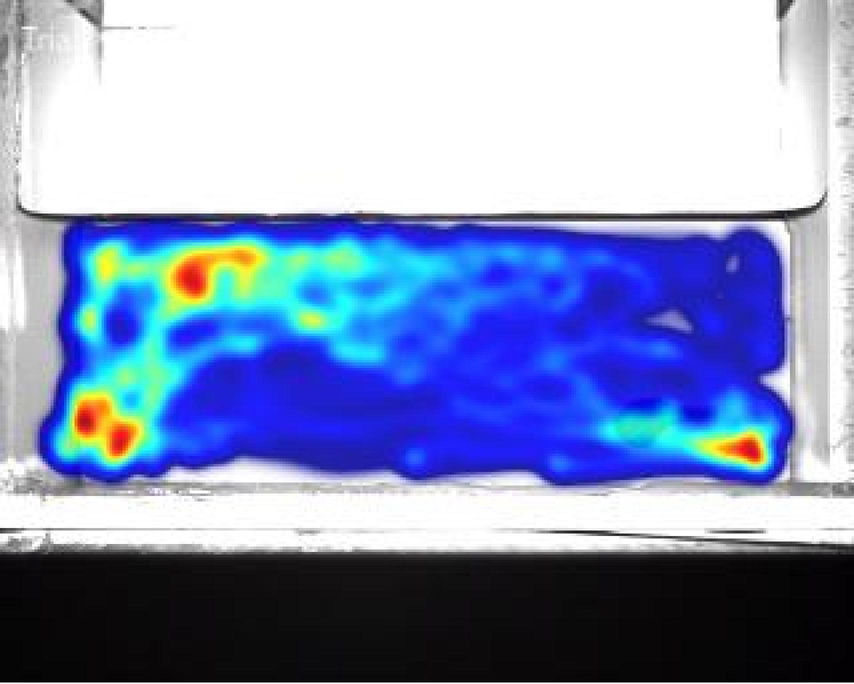

Trial 163

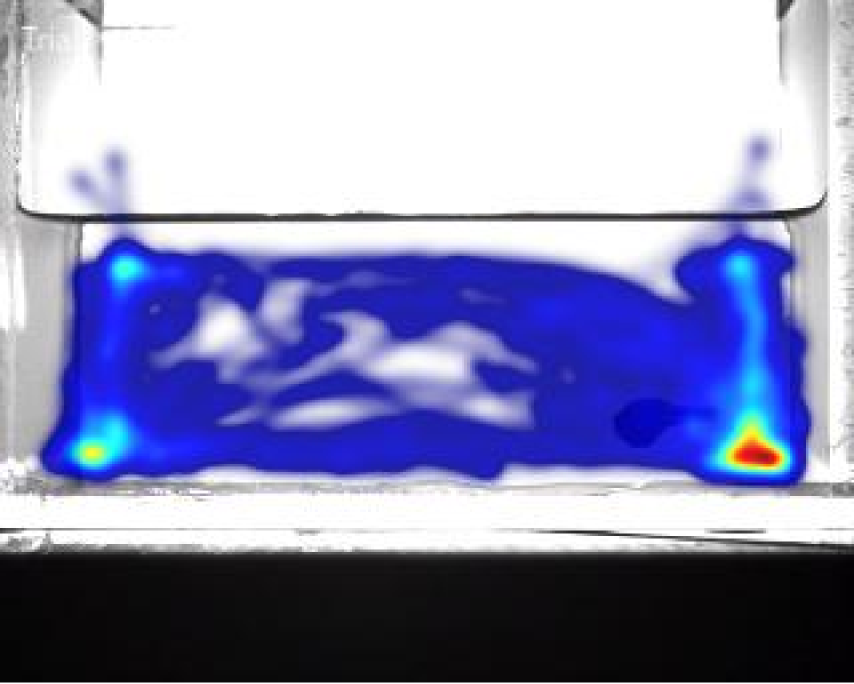

Trial 164

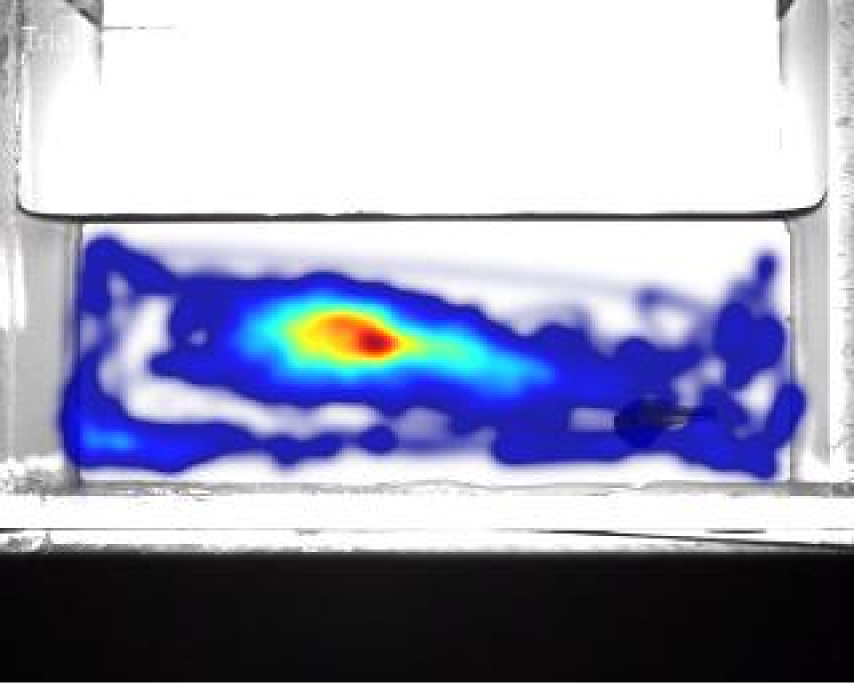

Trial 165

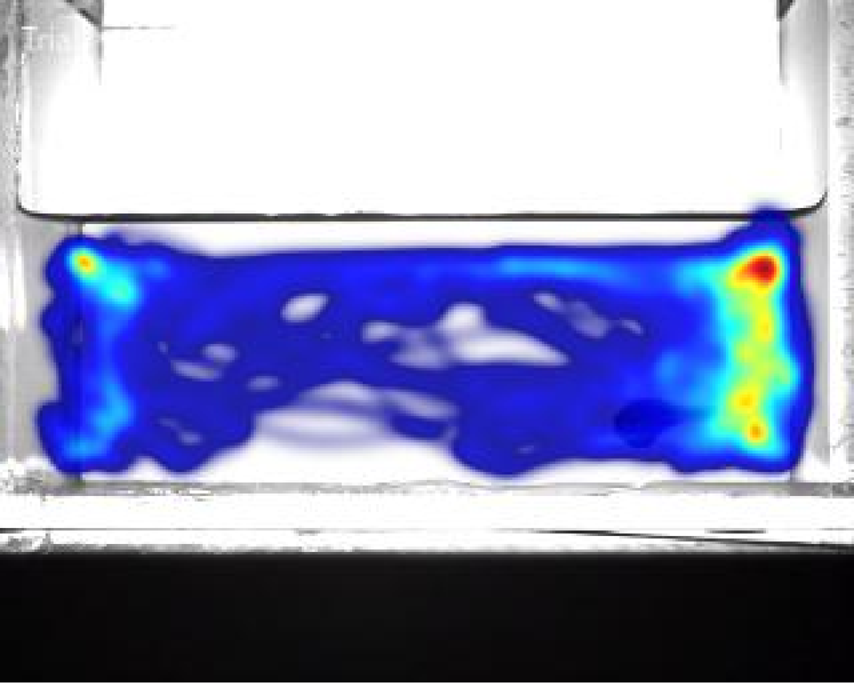

Trial 166

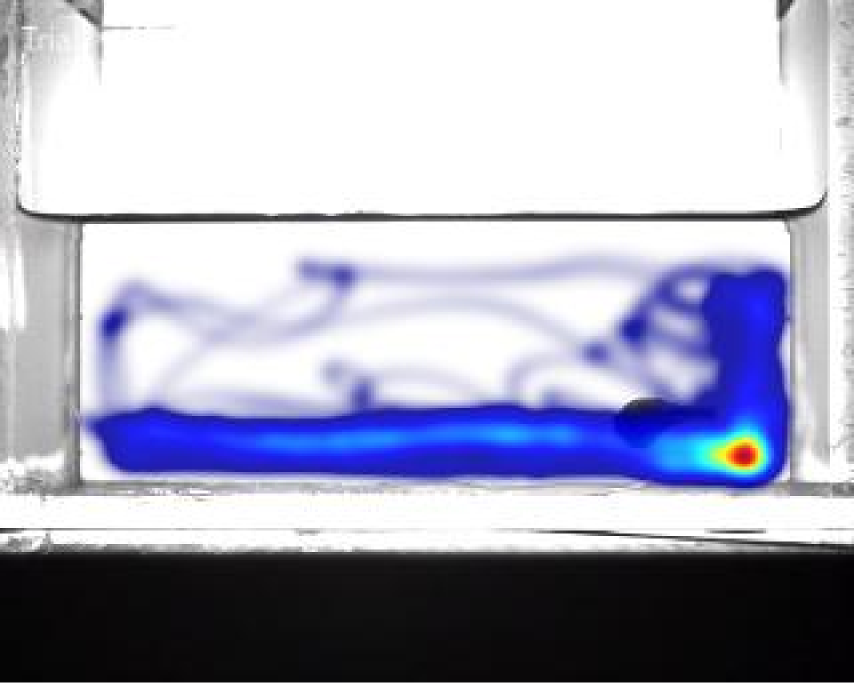

Trial 167

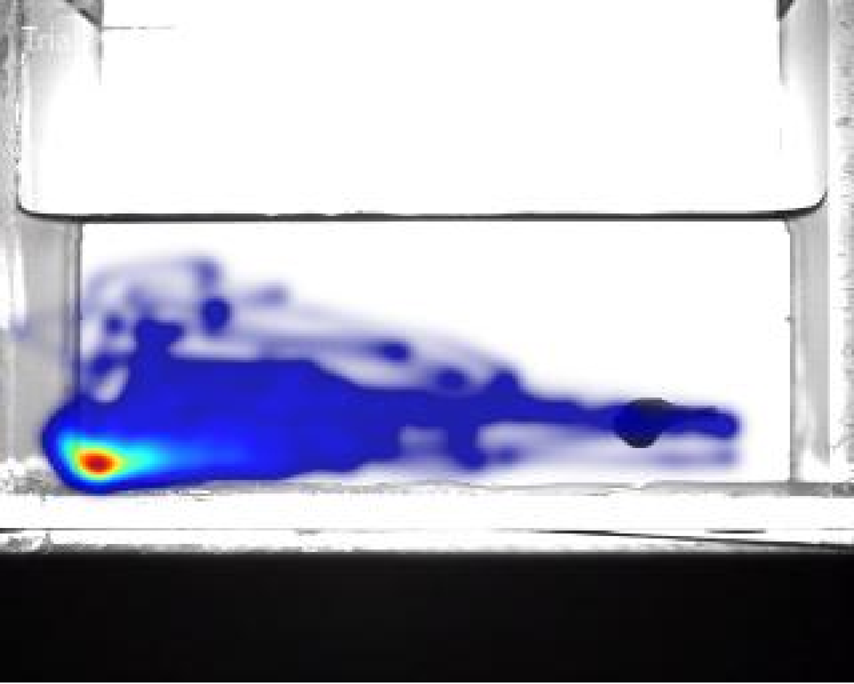

Trial 168

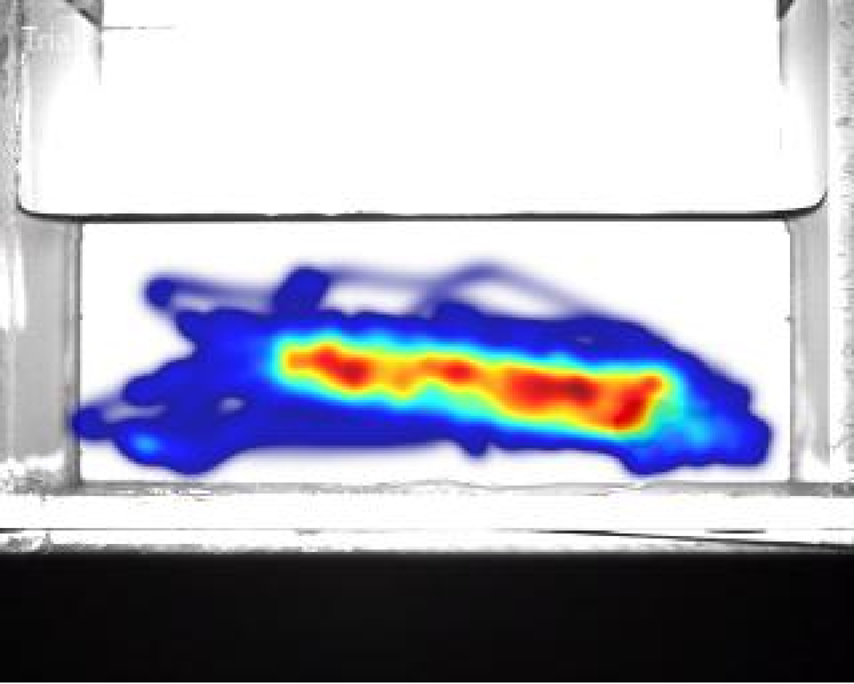

Trial 169

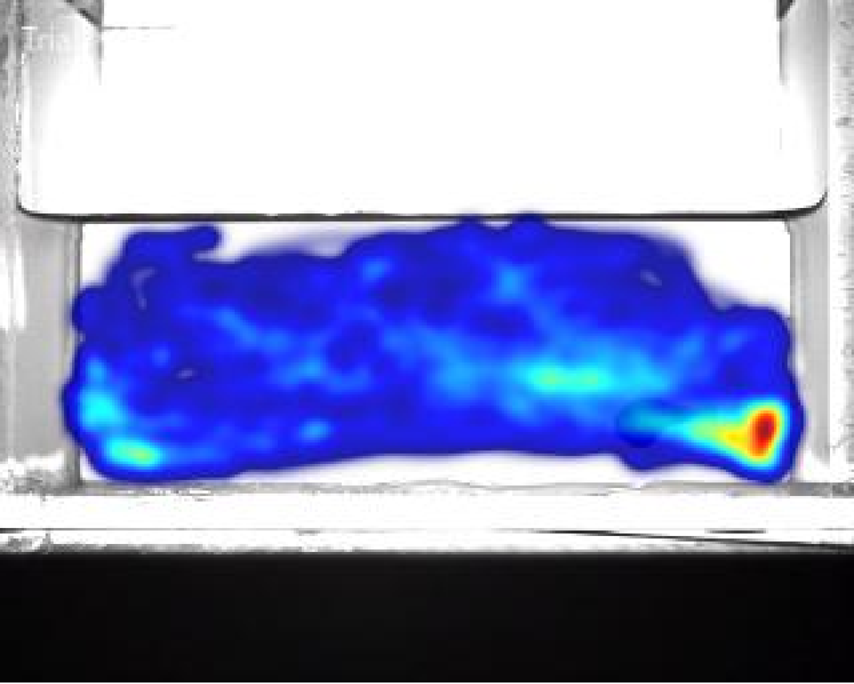

Trial 170

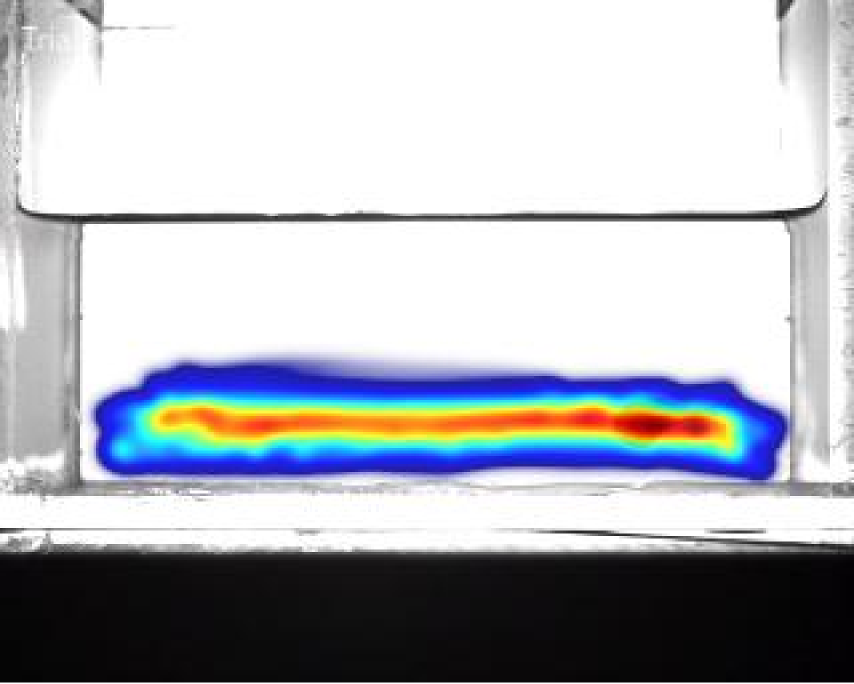

Trial 171

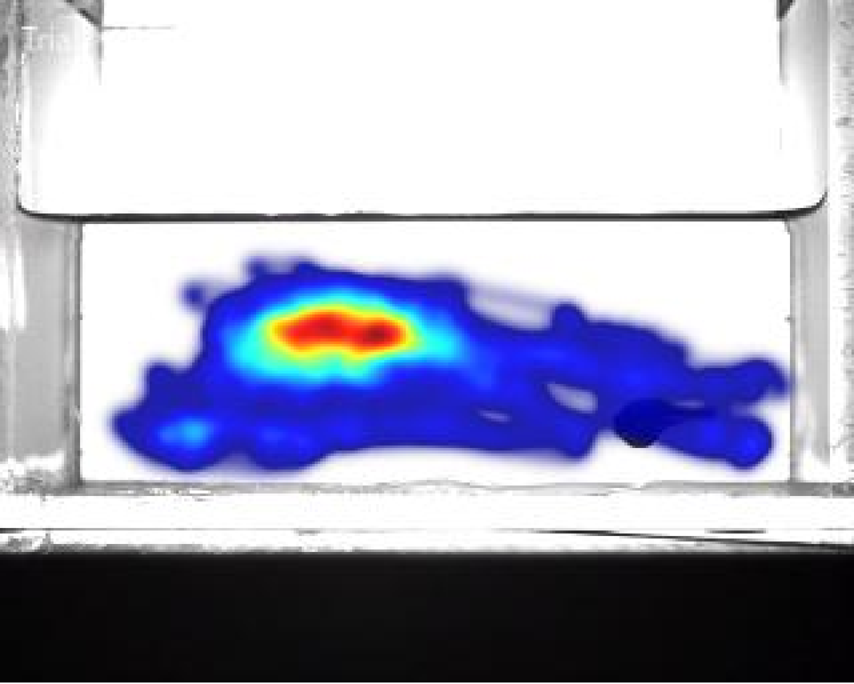

Trial 172

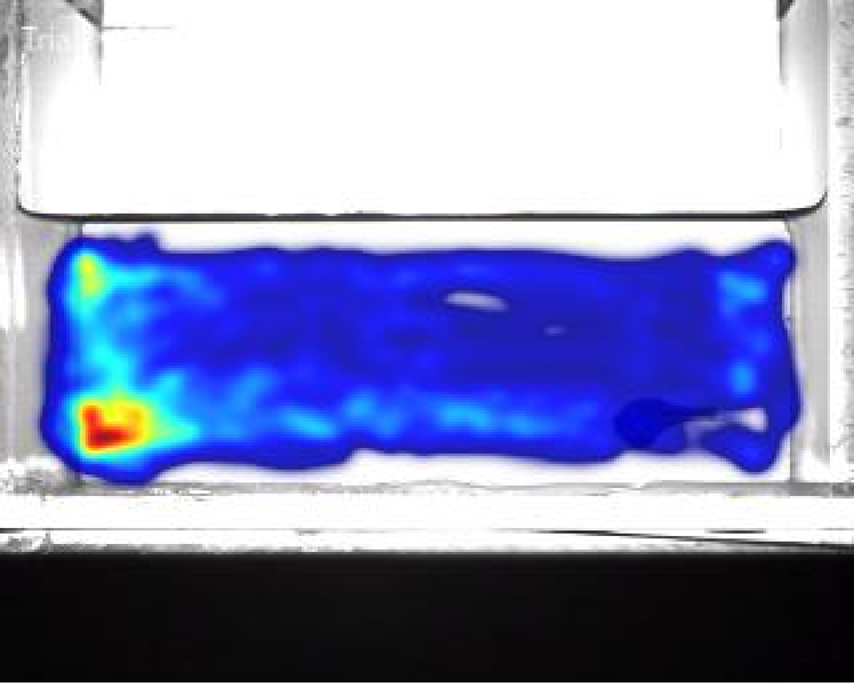

Trial 173

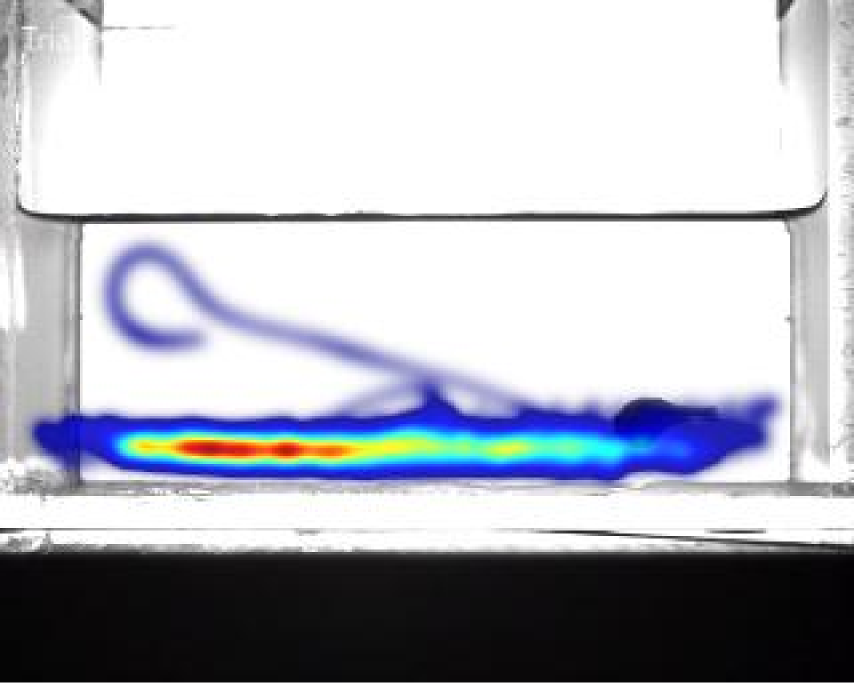

Trial 174

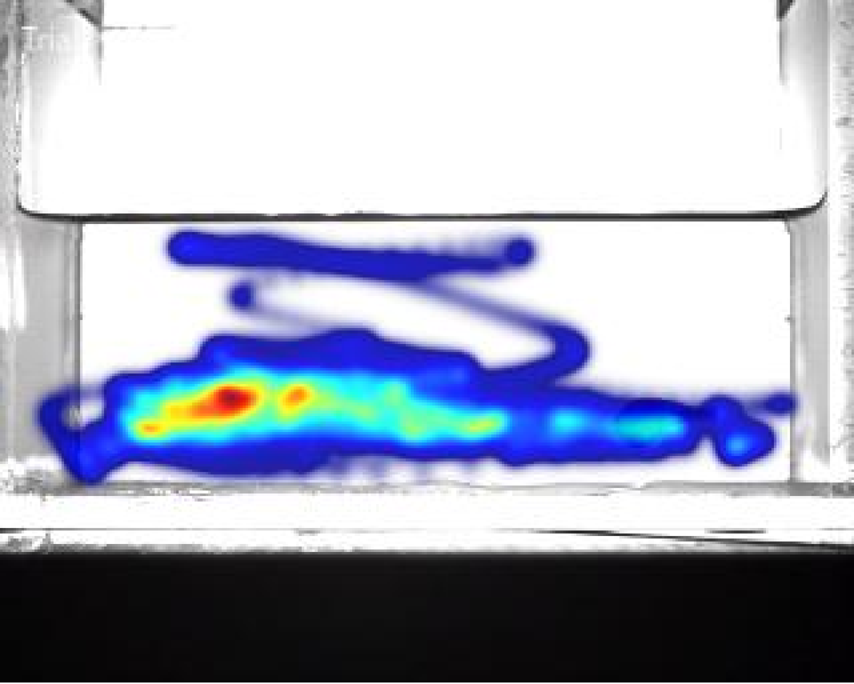

Trial 175

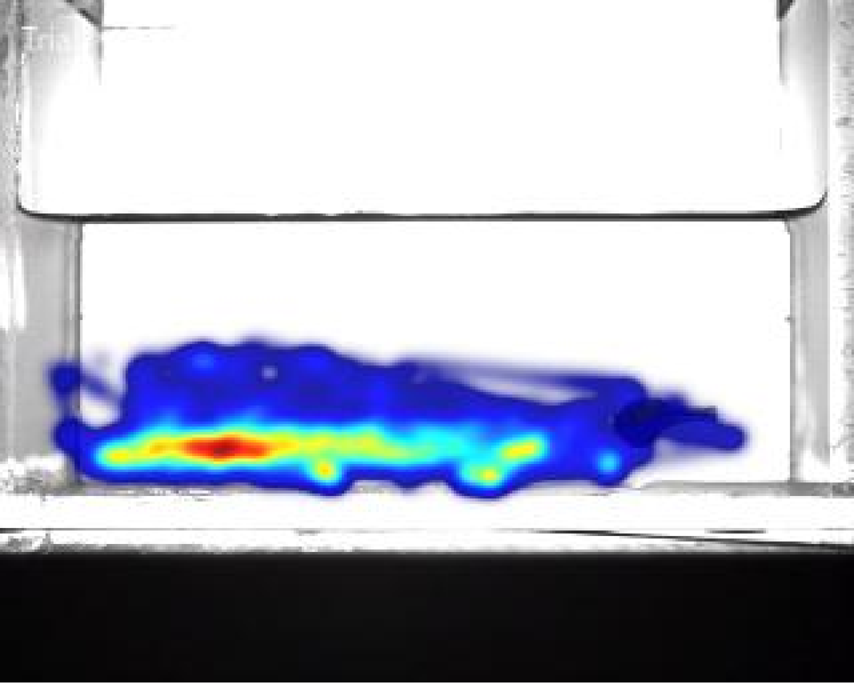

Trial 176

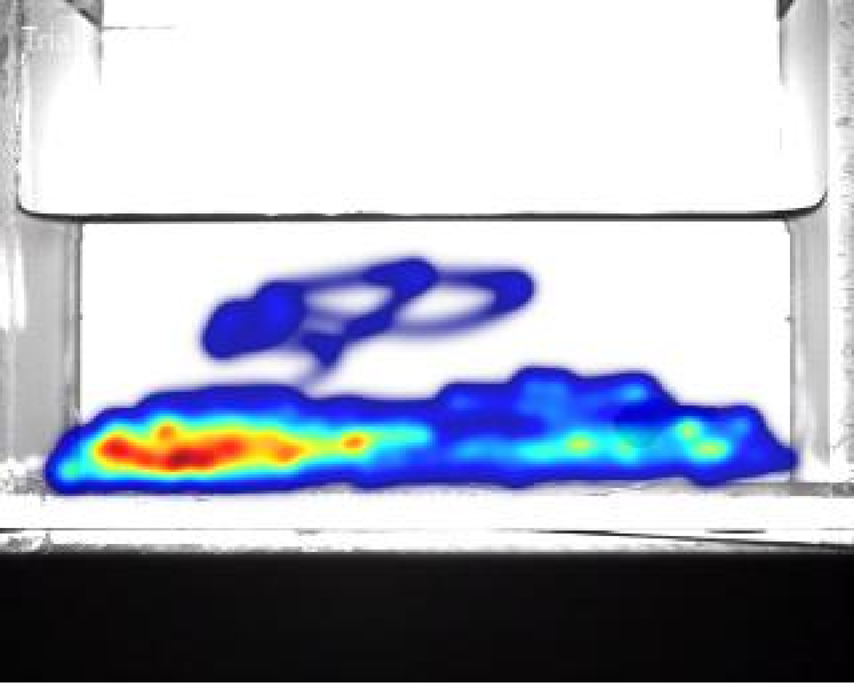

Trial 177

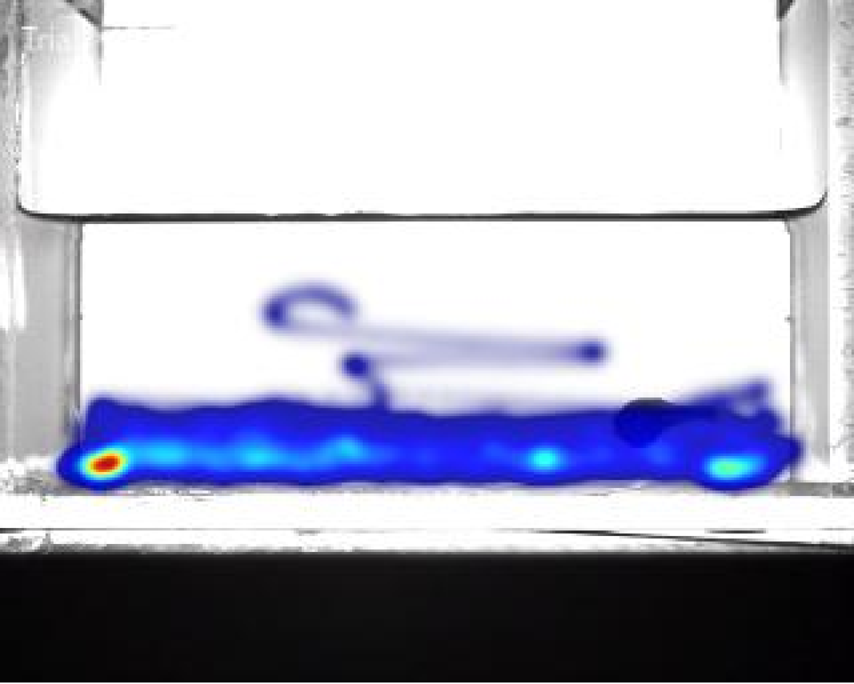

Trial 178

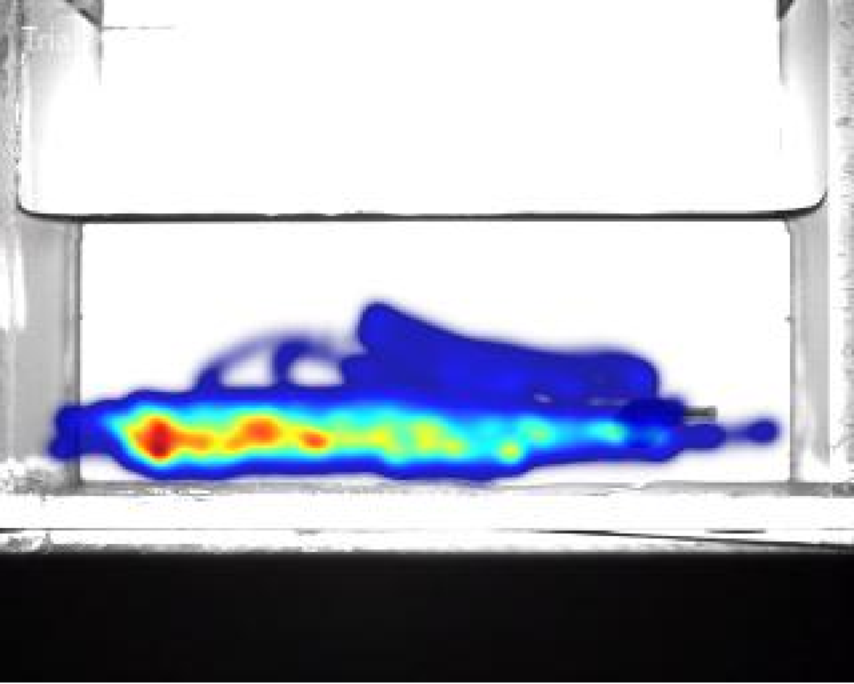

Trial 179

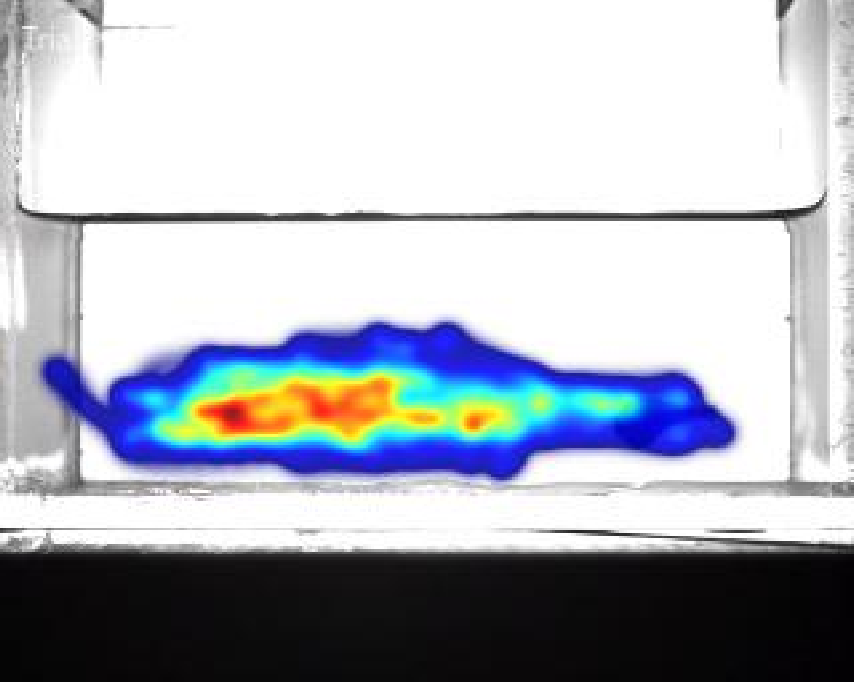

Trial 180

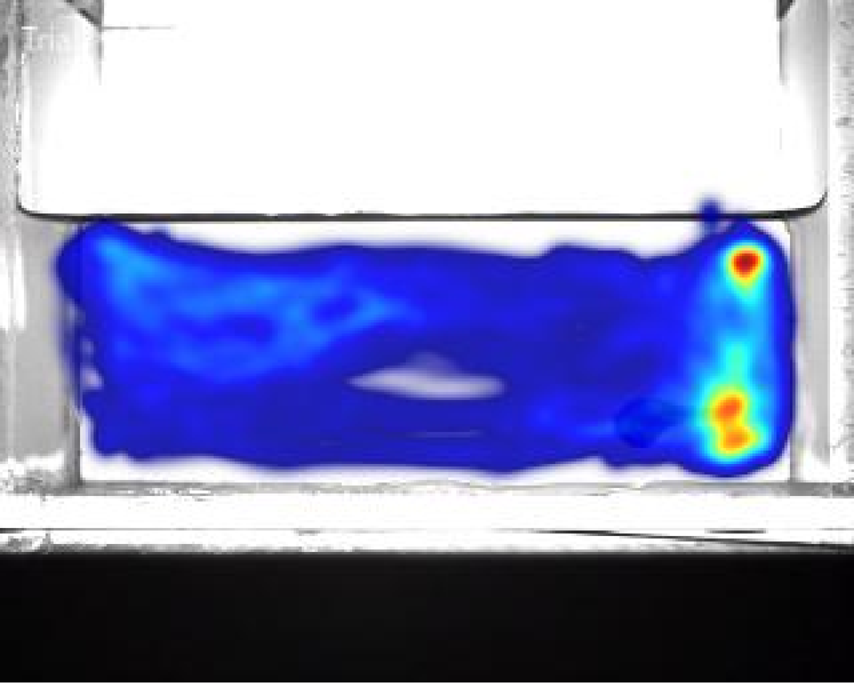

Trial 181

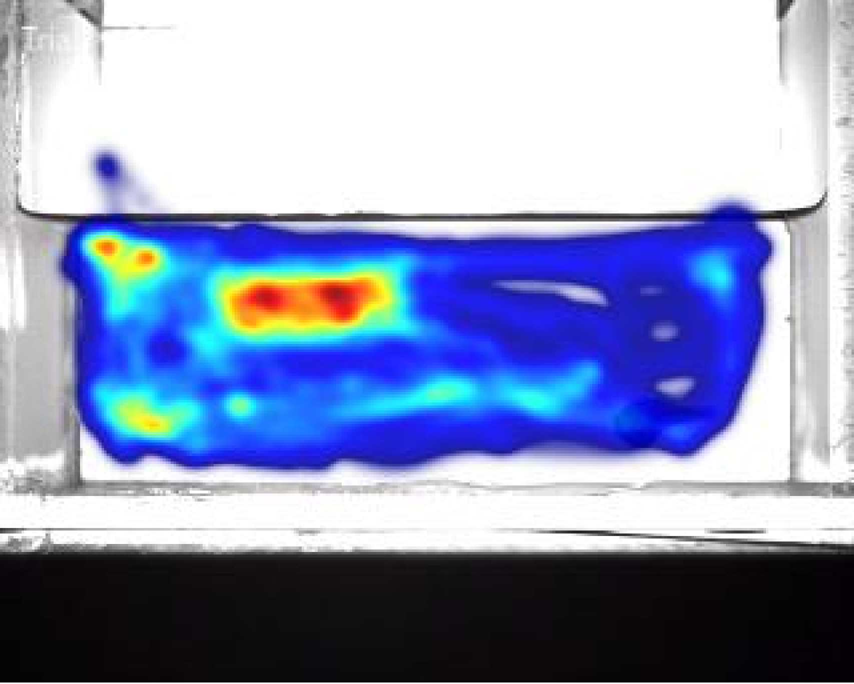

Trial 182

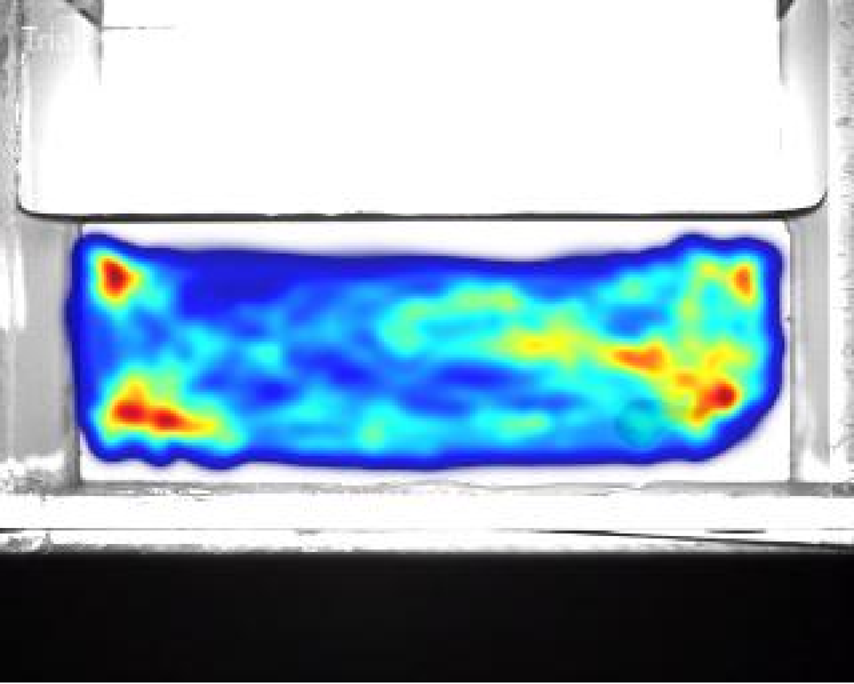

Trial 183

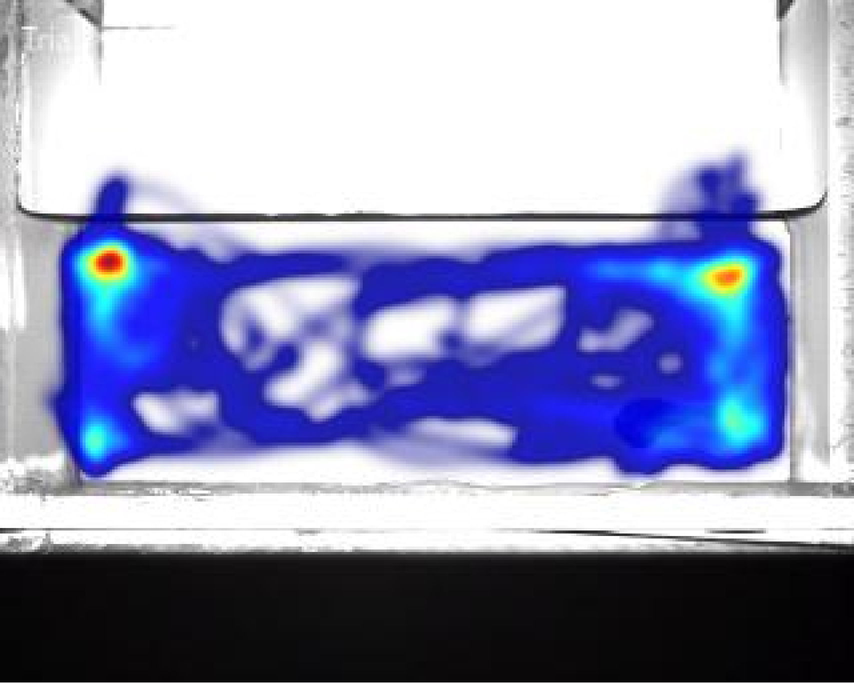

Trial 184

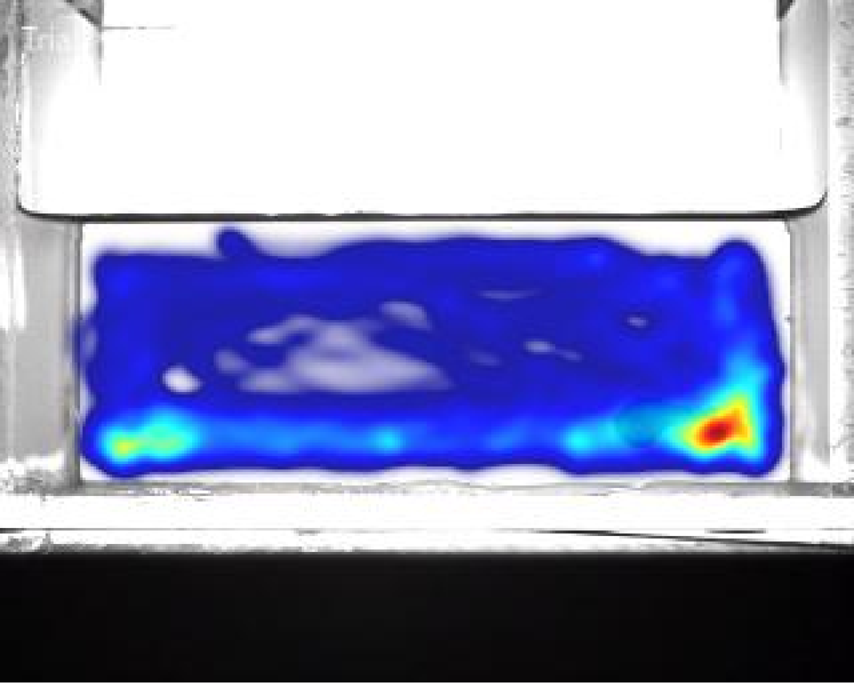

Trial 185

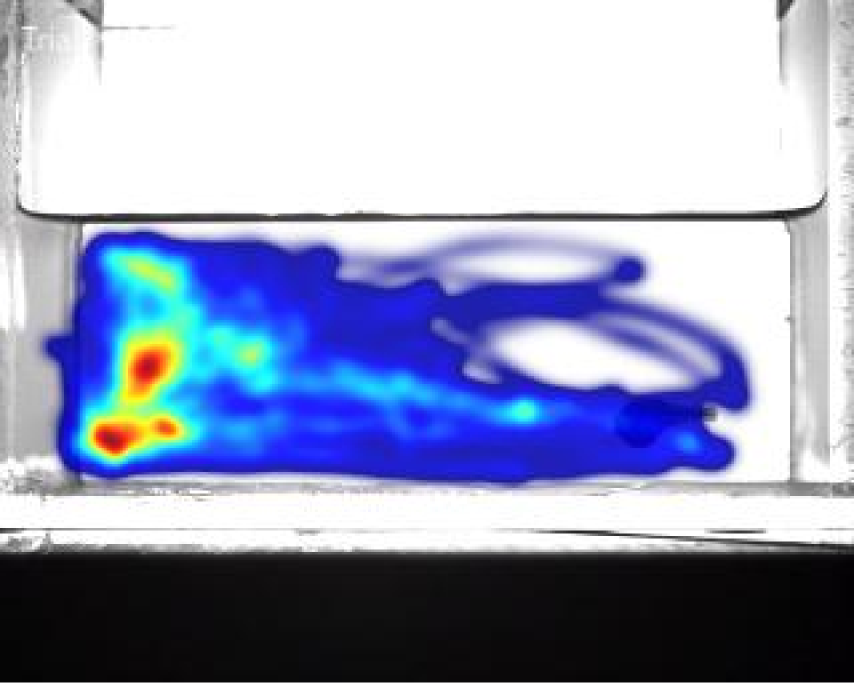

Trial 186

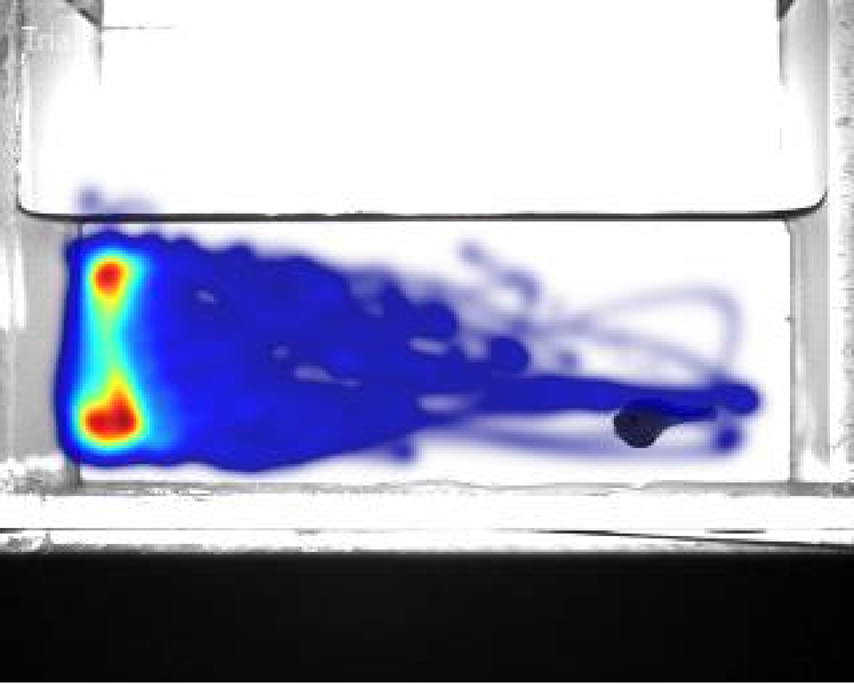

Trial 187

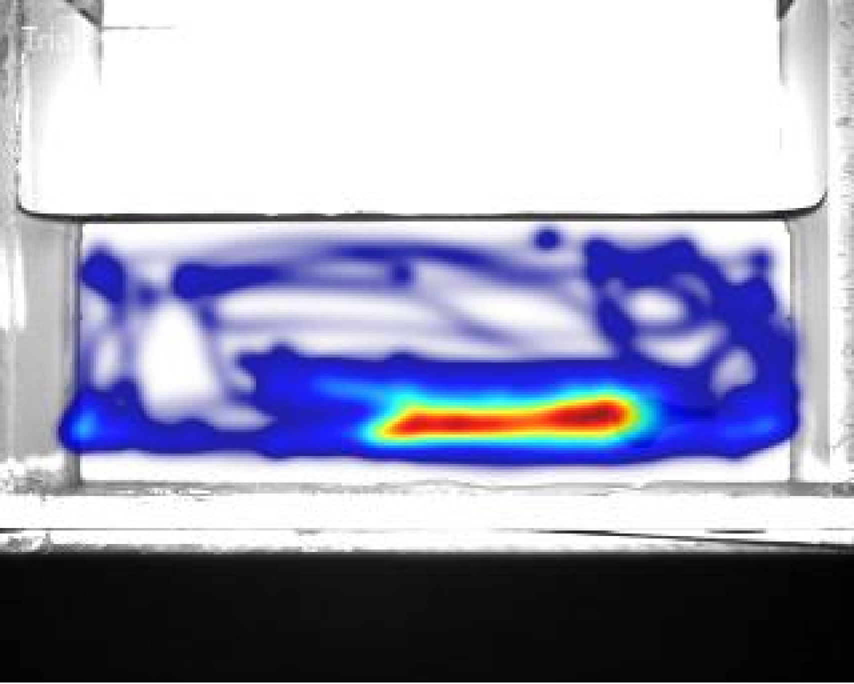

Trial 188

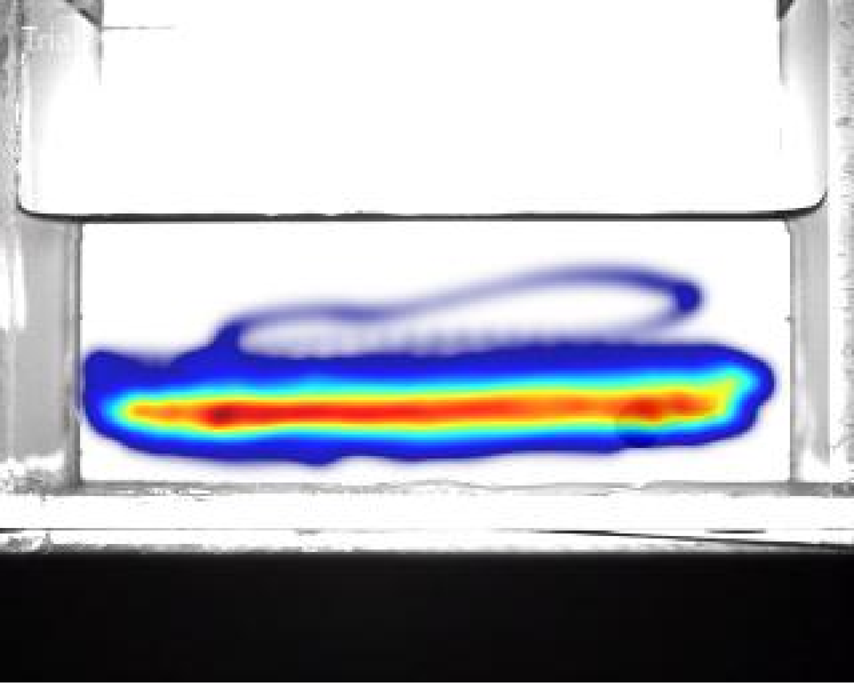

Trial 189

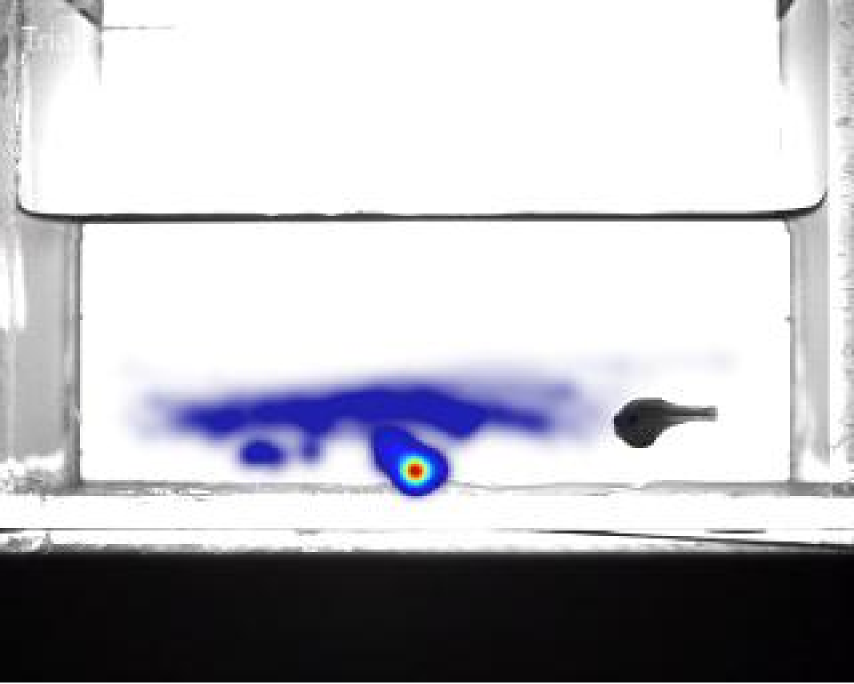

Trial 190

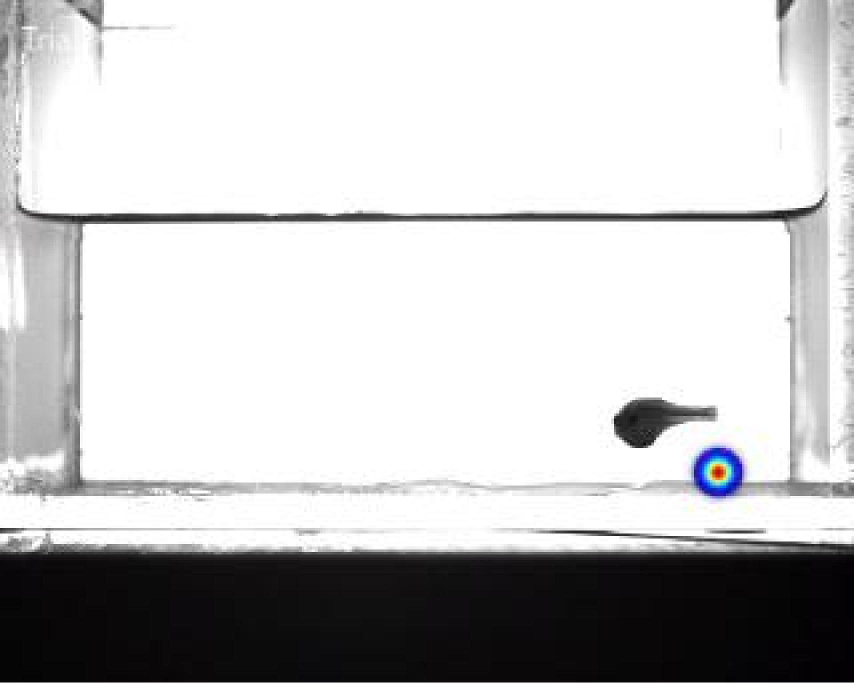

Trial 191

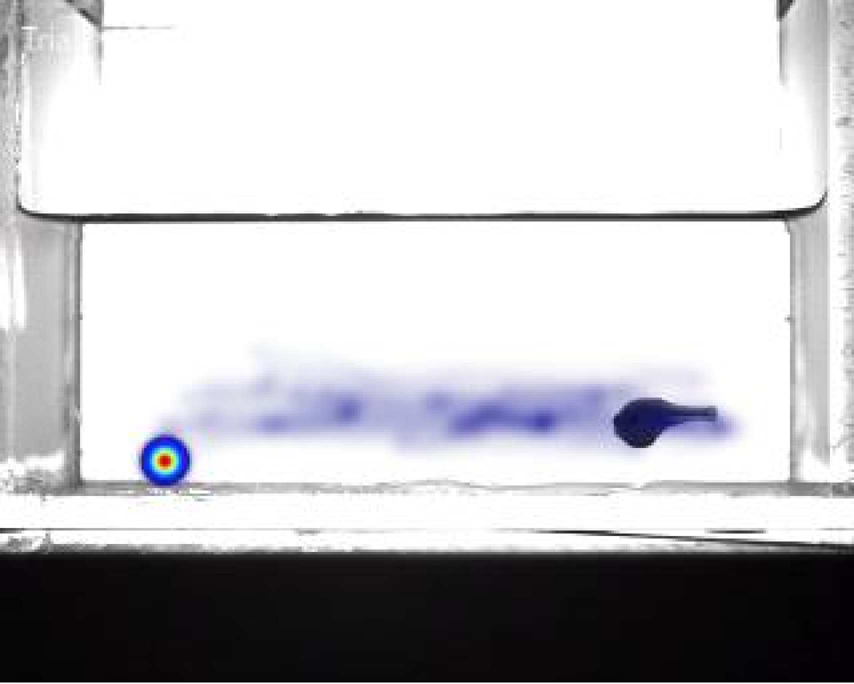

Trial 192

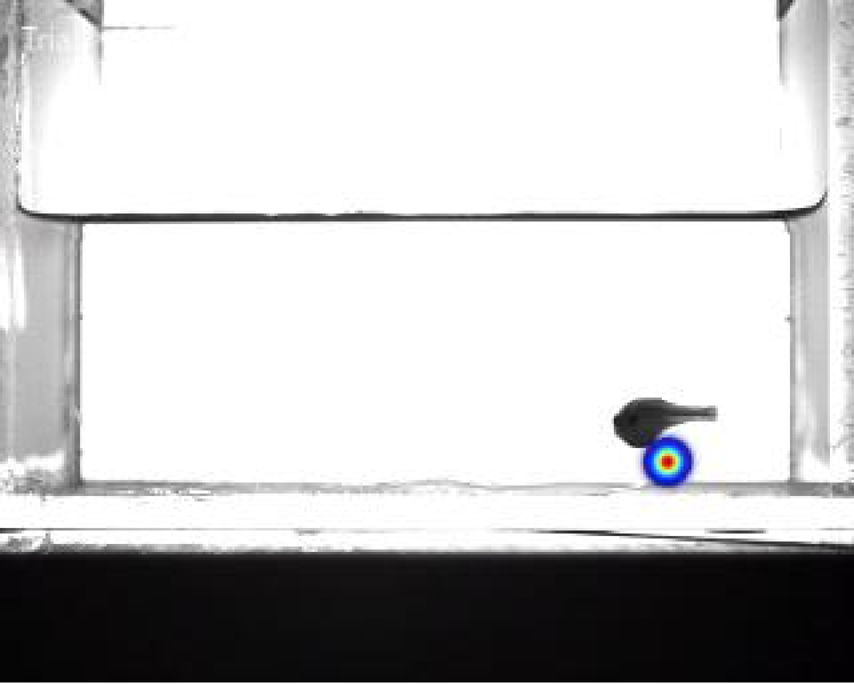

Trial 193

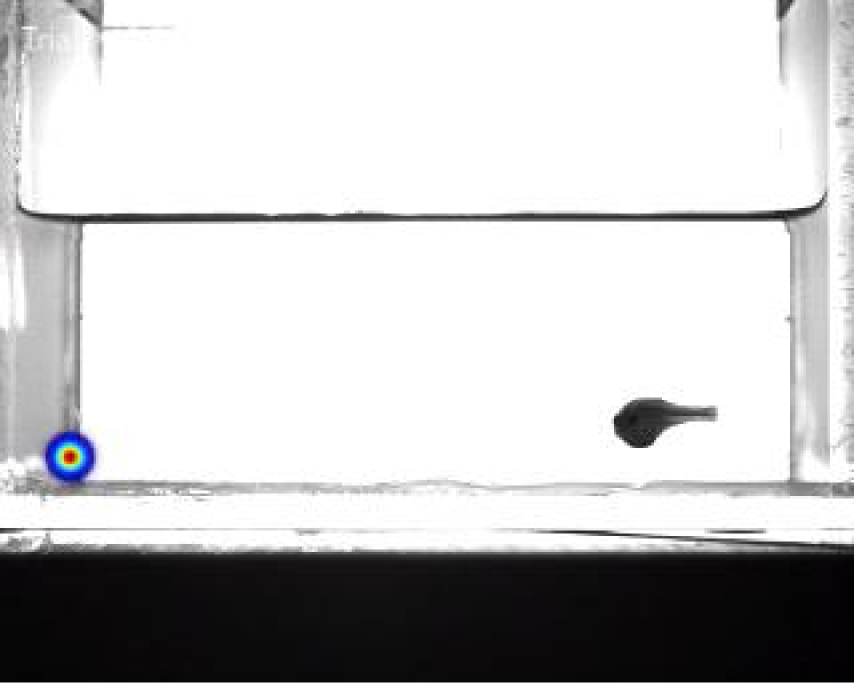

Trial 194

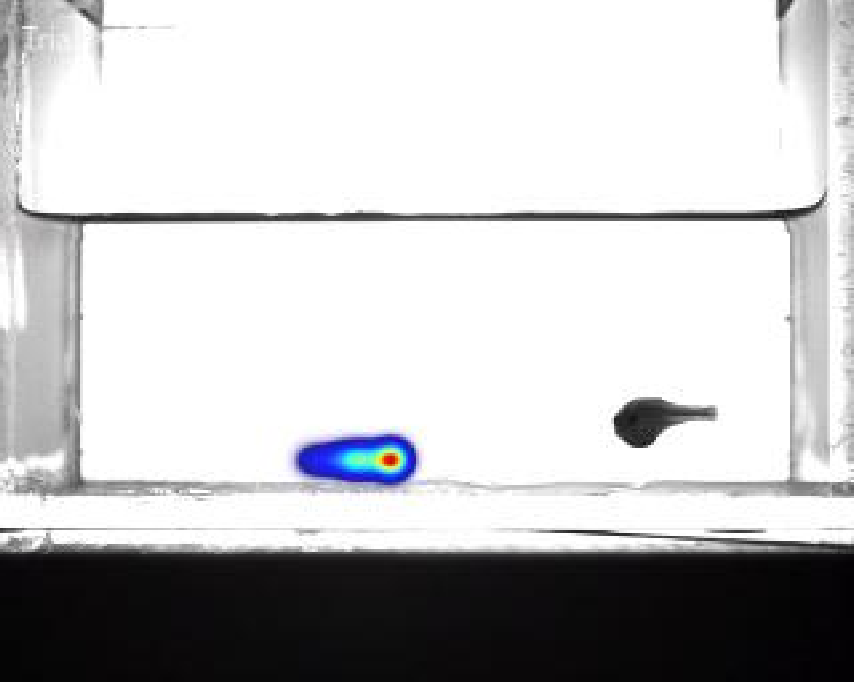

Trial 195

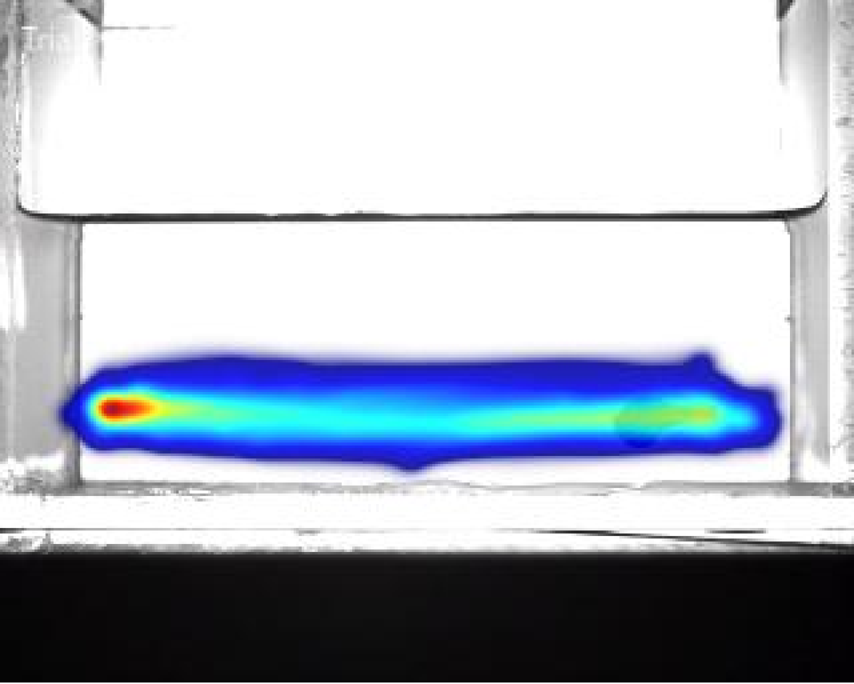

Trial 196

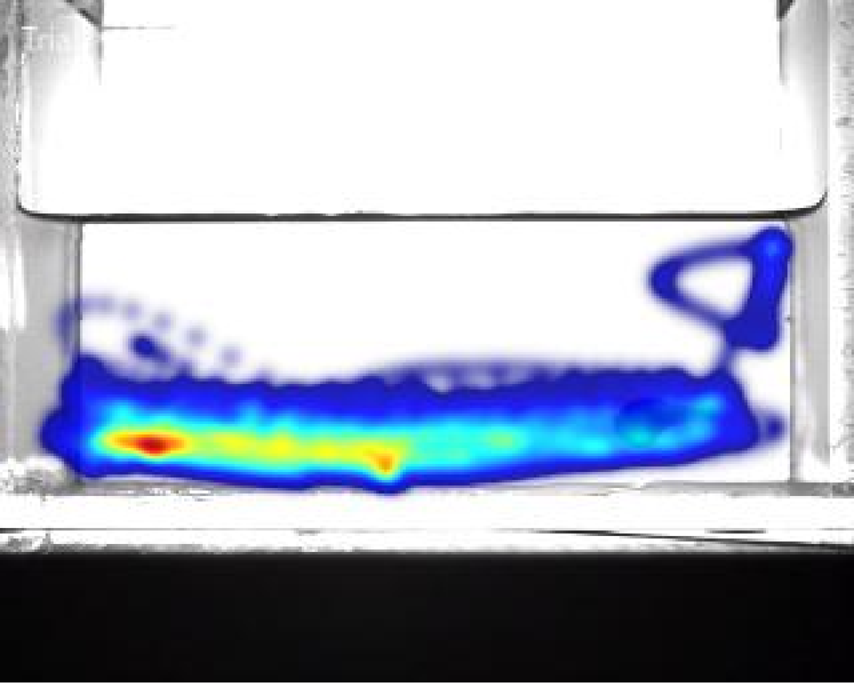

Trial 197

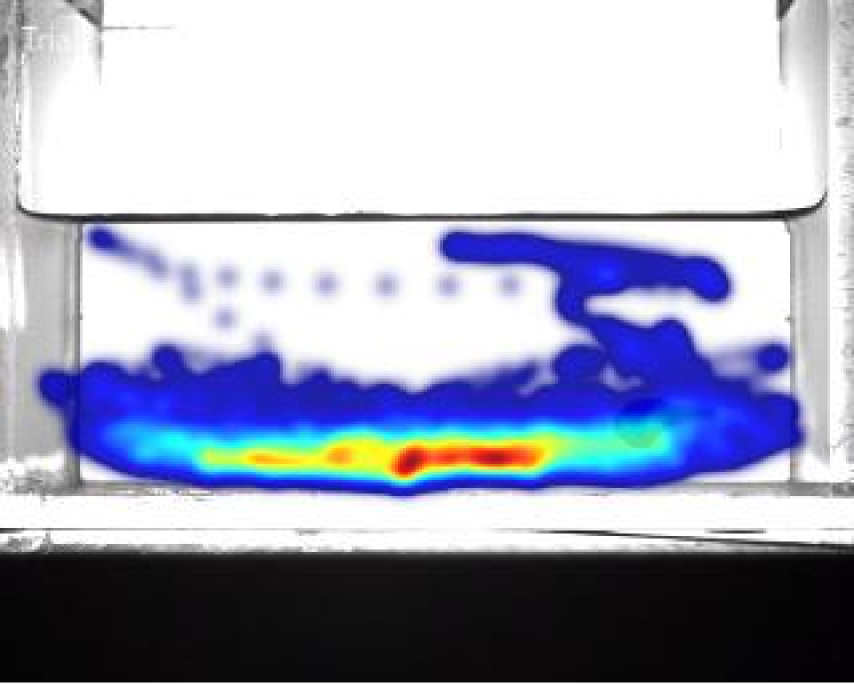

Trial 198

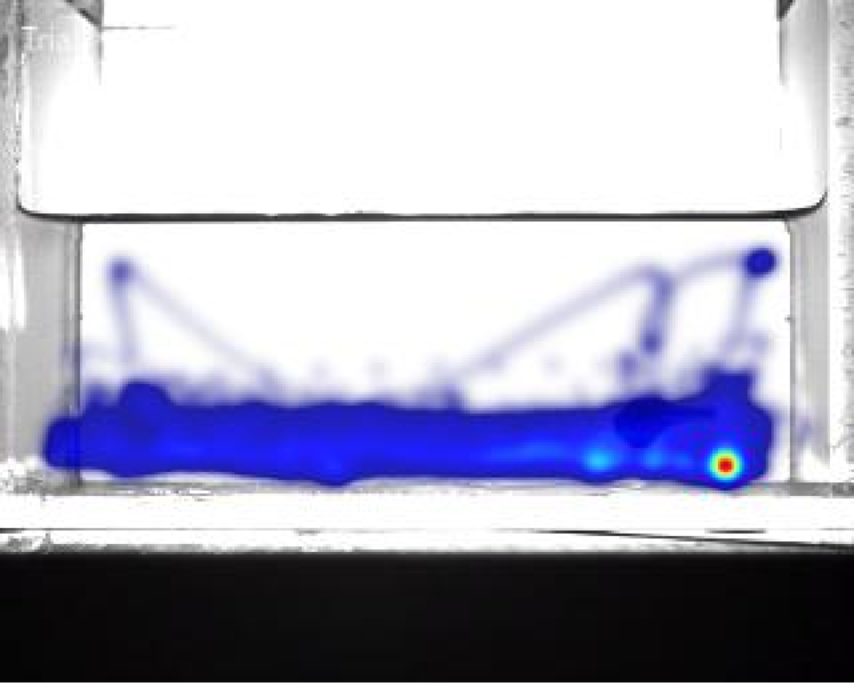

Trial 199

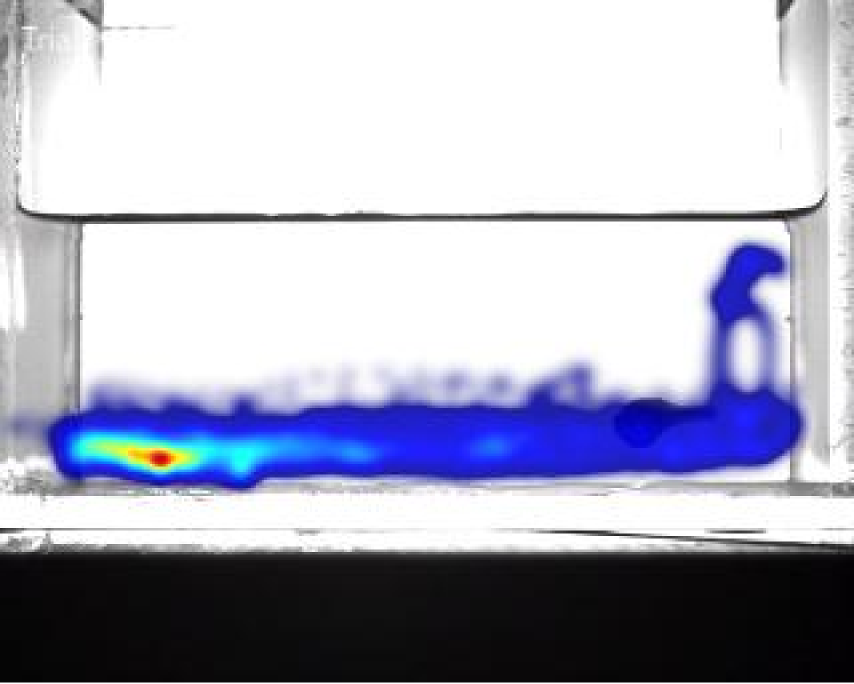

Trial 200

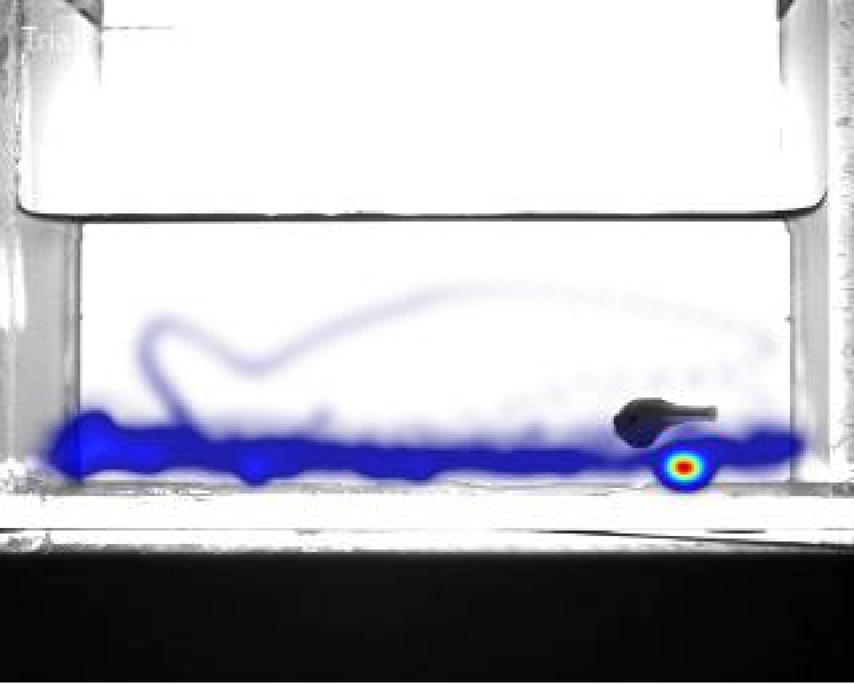

Trial 201

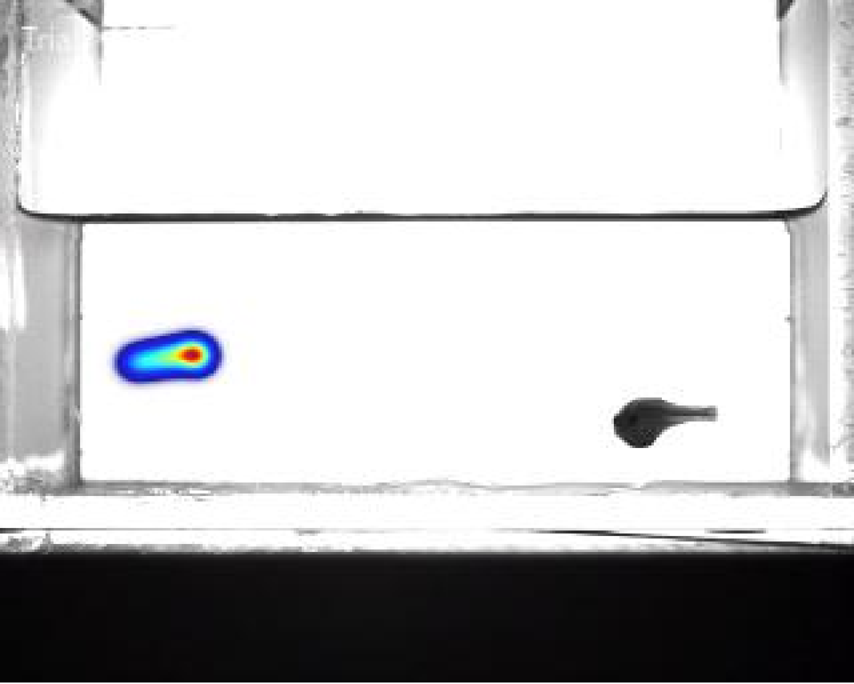

Trial 202

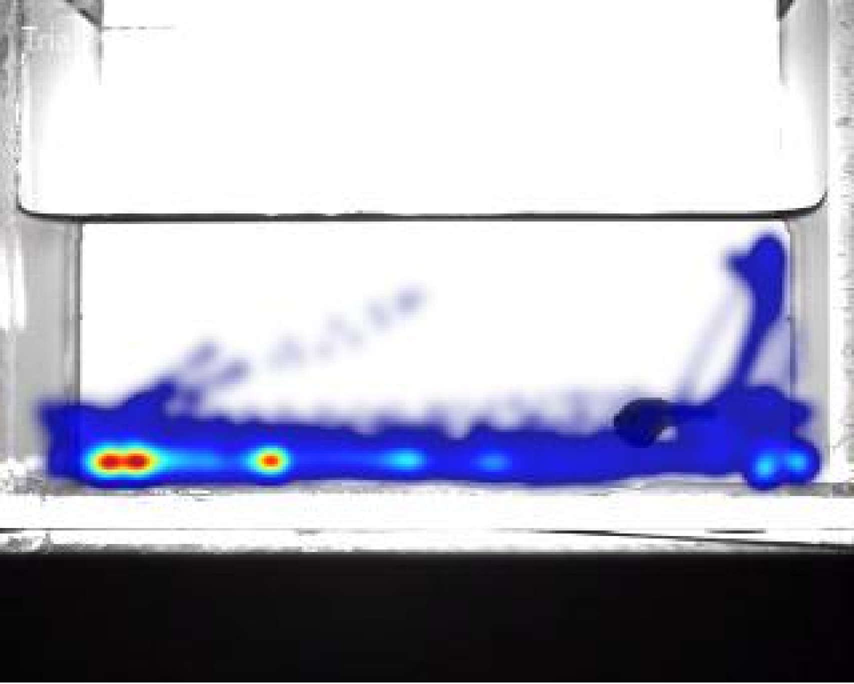

Trial 203

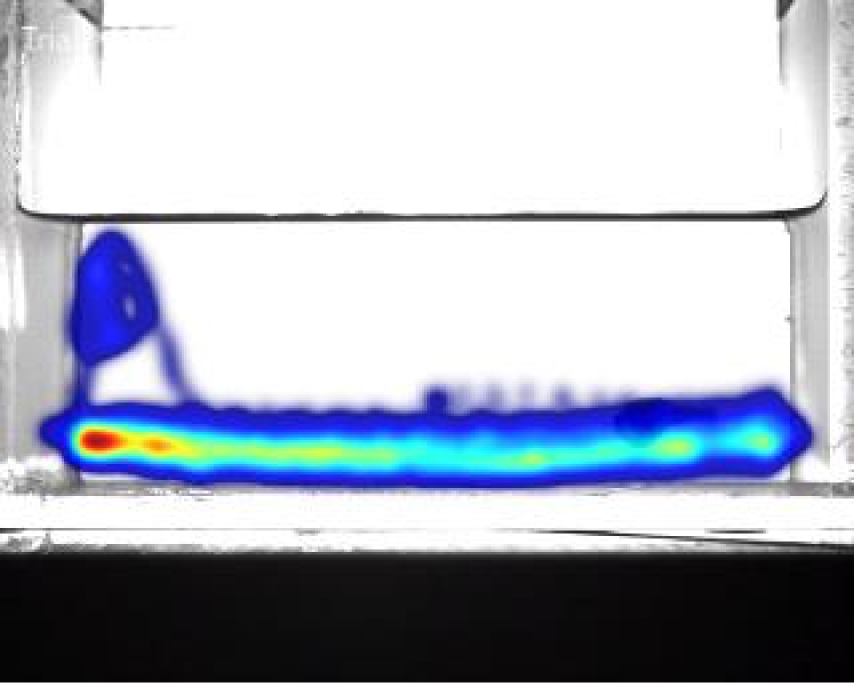

Trial 204

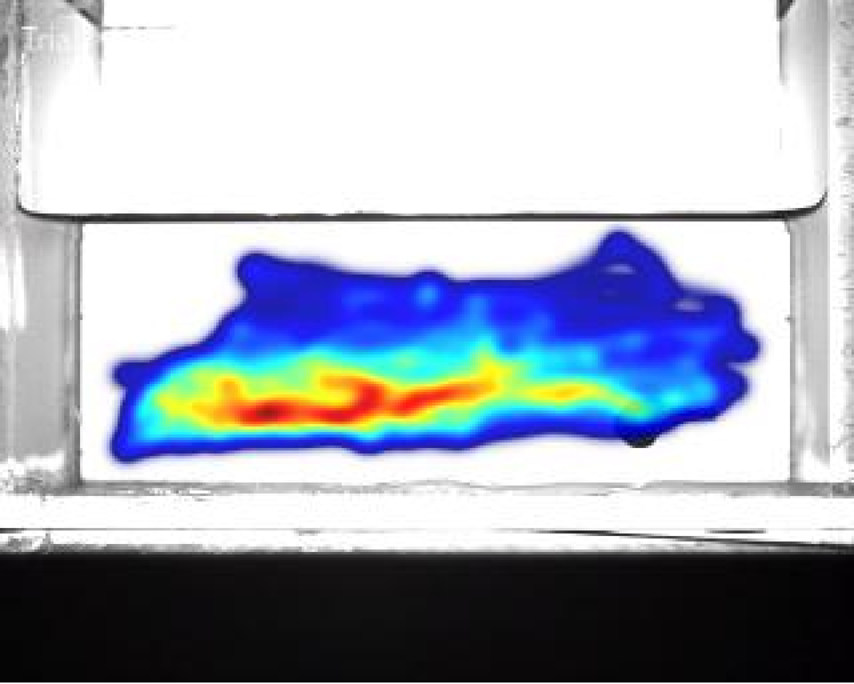

Trial 205

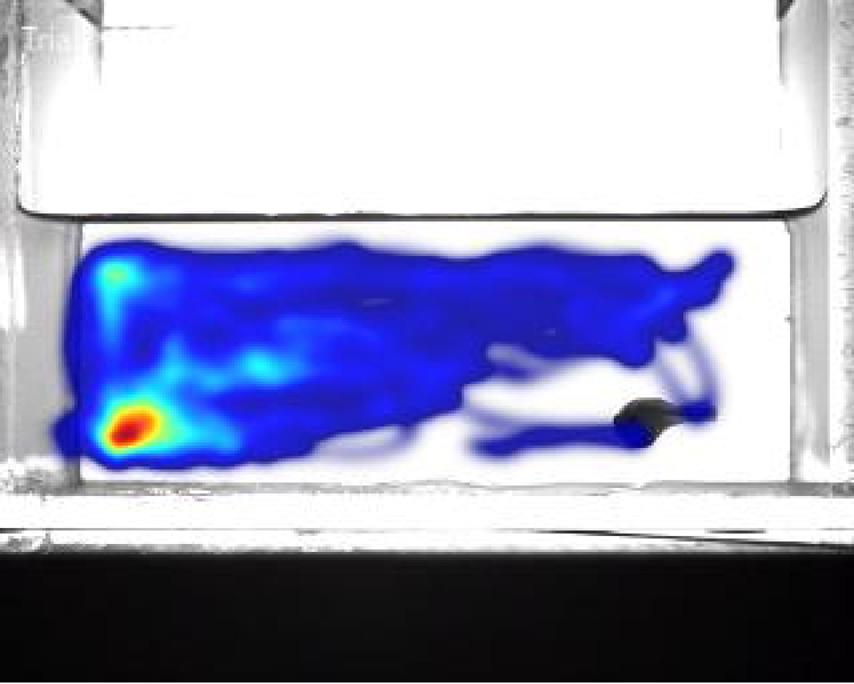

Trial 206

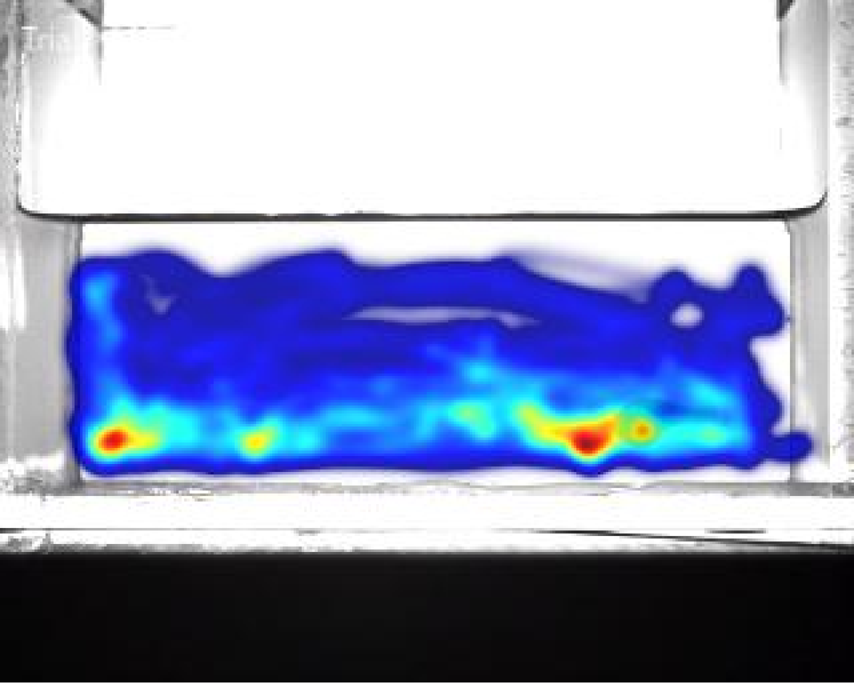

Trial 207

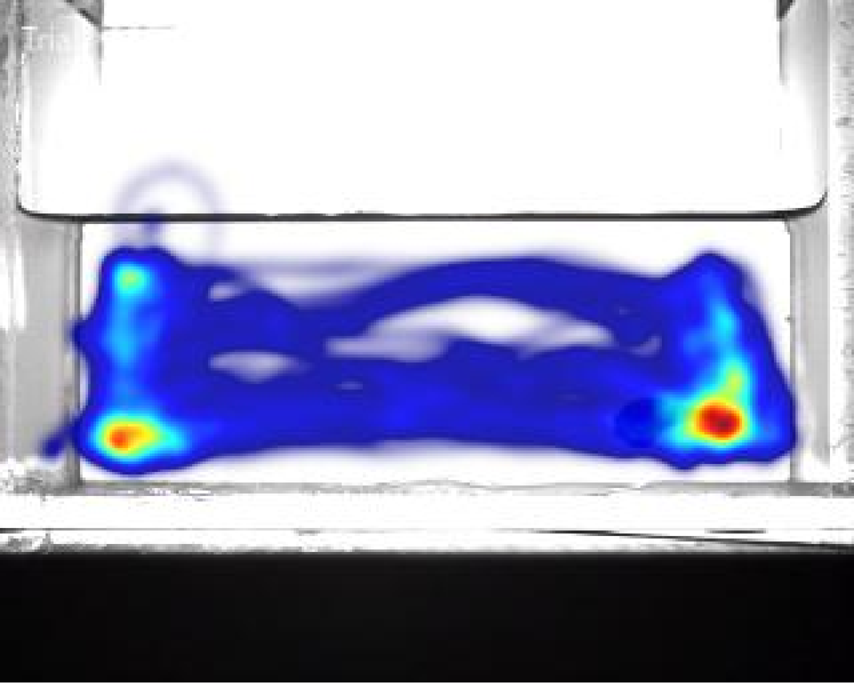

Trial 208

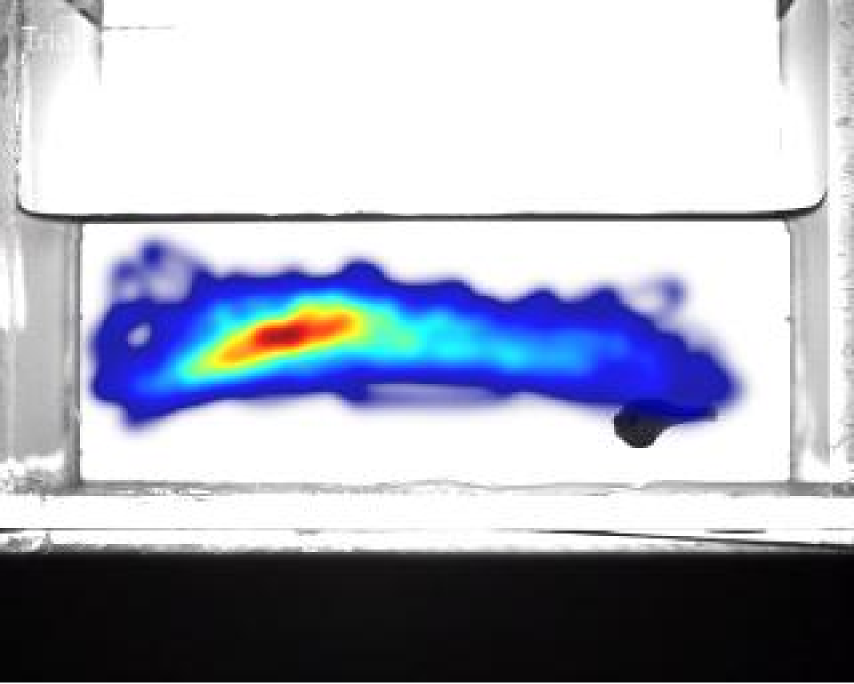

Trial 209

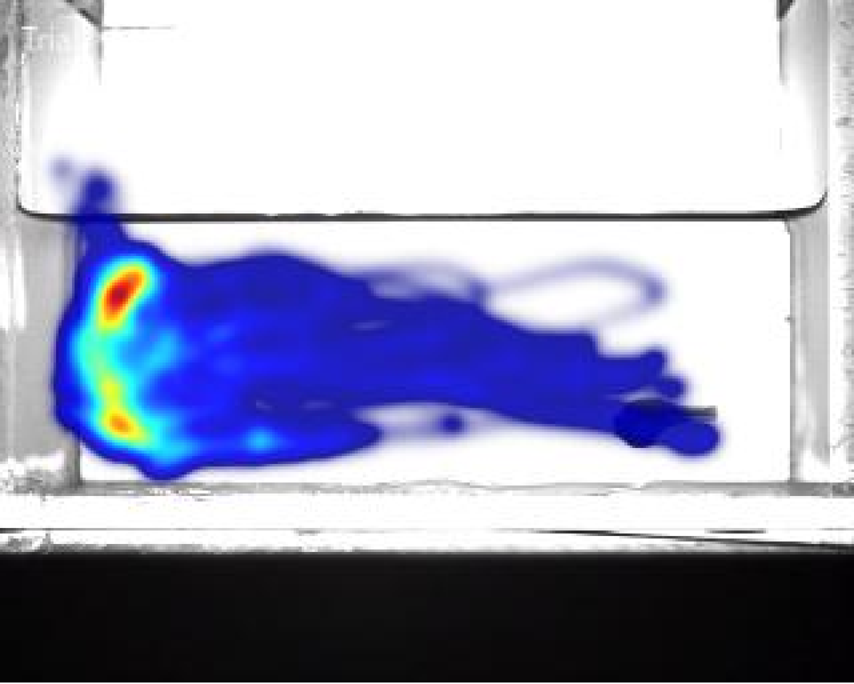

Trial 210

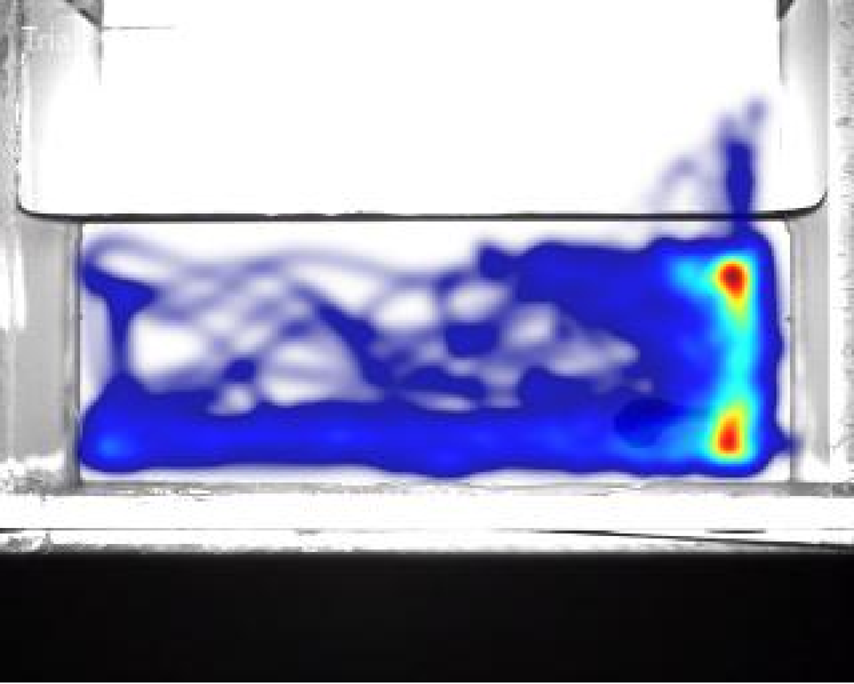

Trial 211

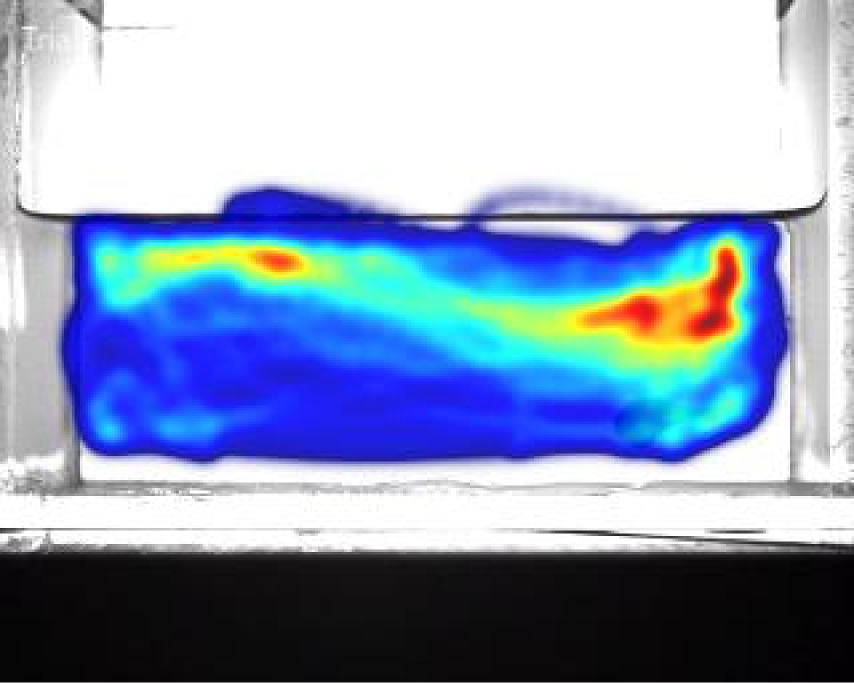

Trial 212

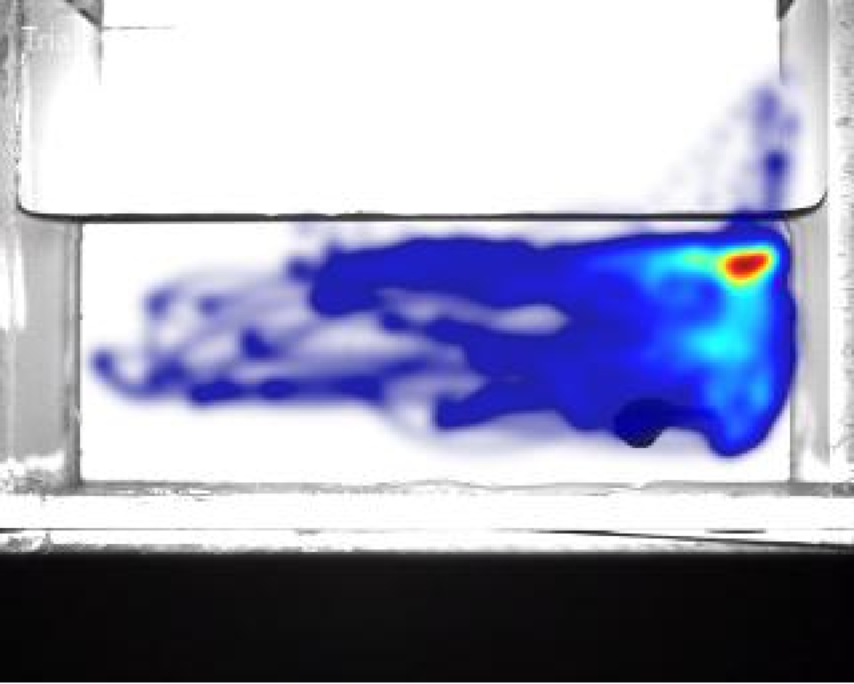

Trial 213

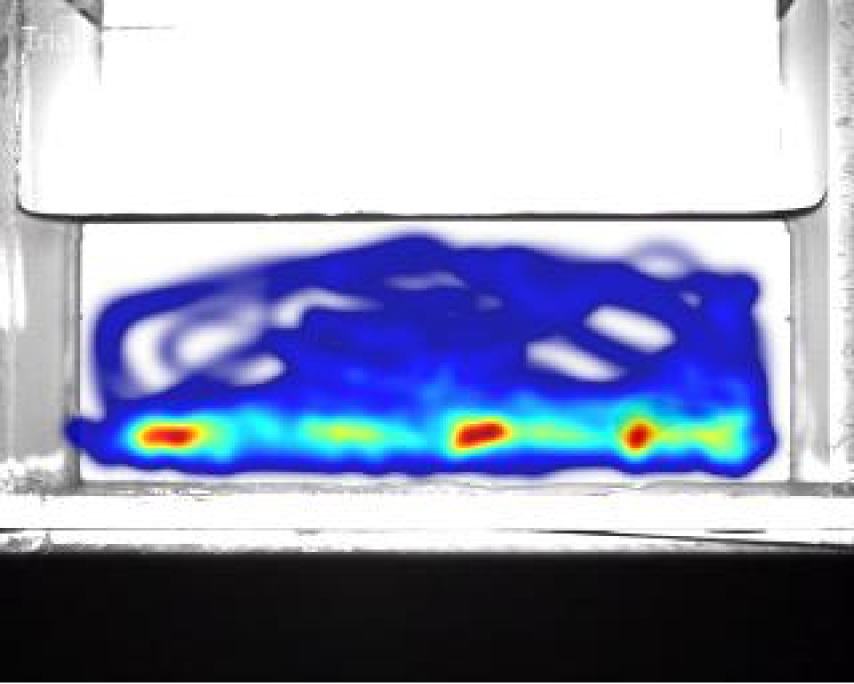

Trial 214

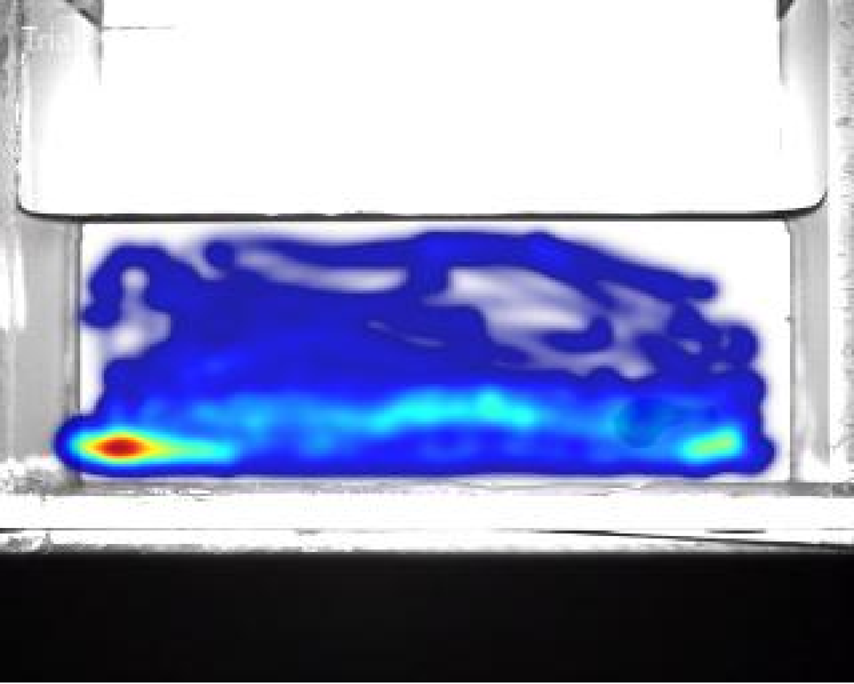

Trial 215

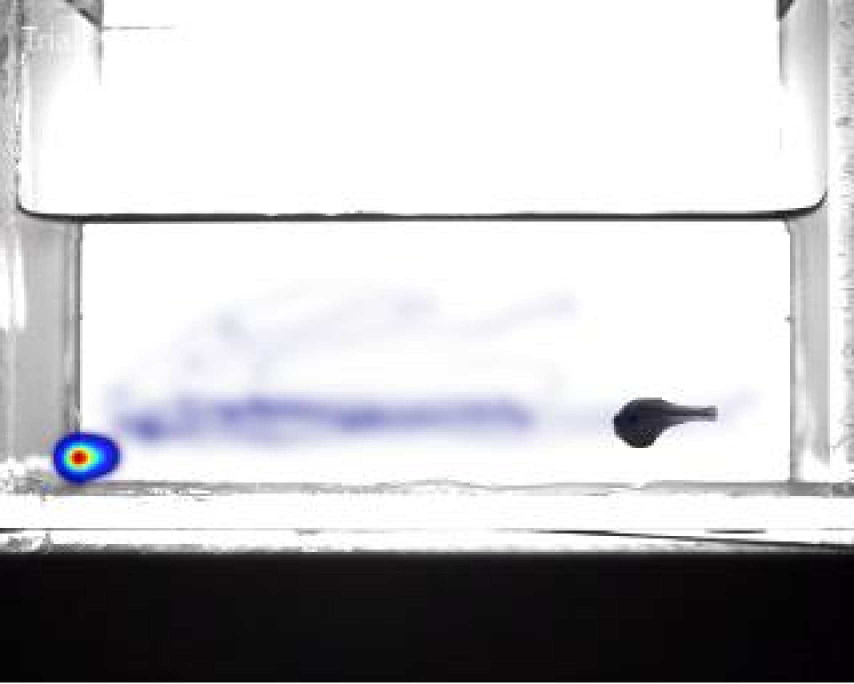

Trial 216

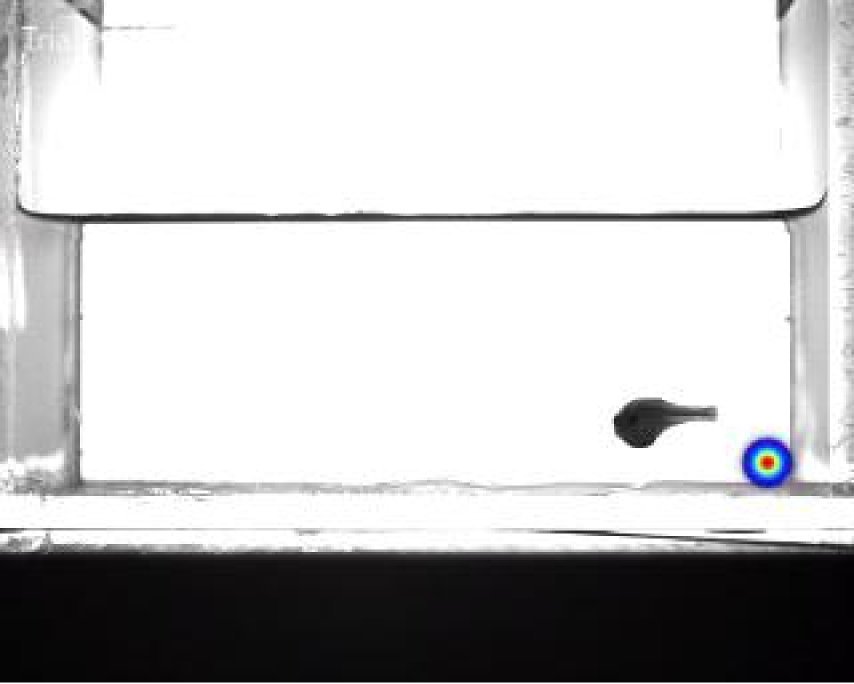

Trial 217

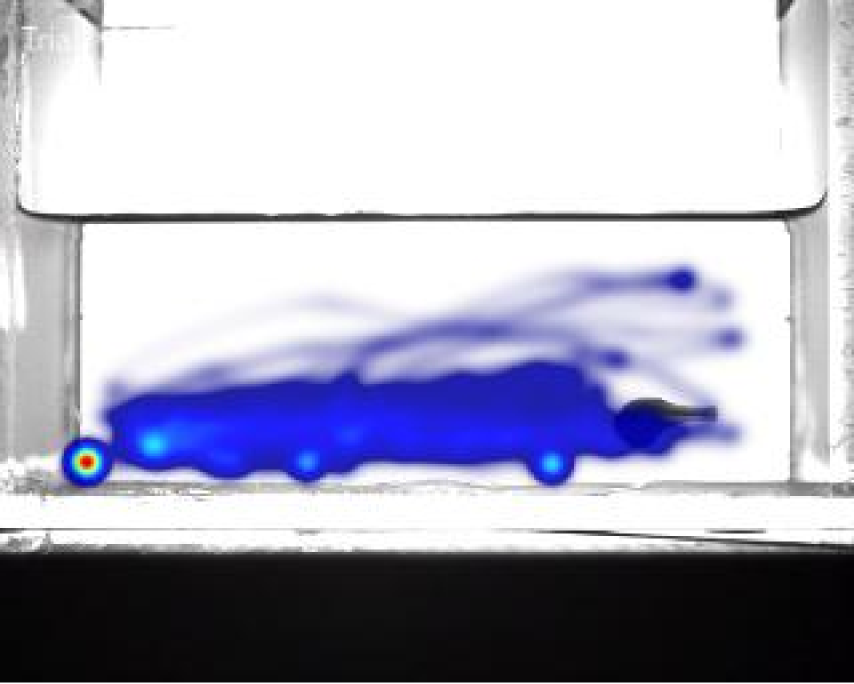

Trial 218

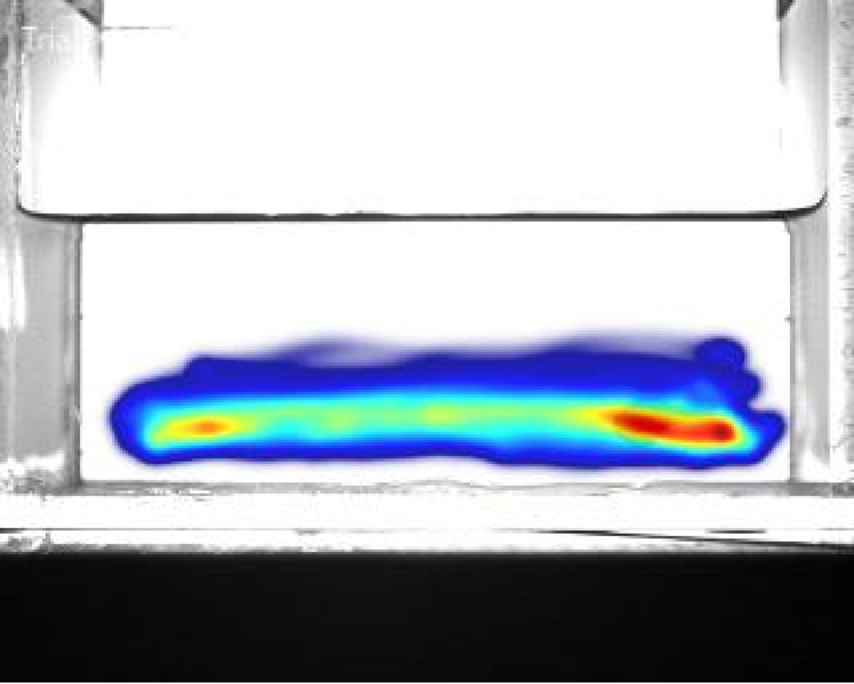

Trial 219

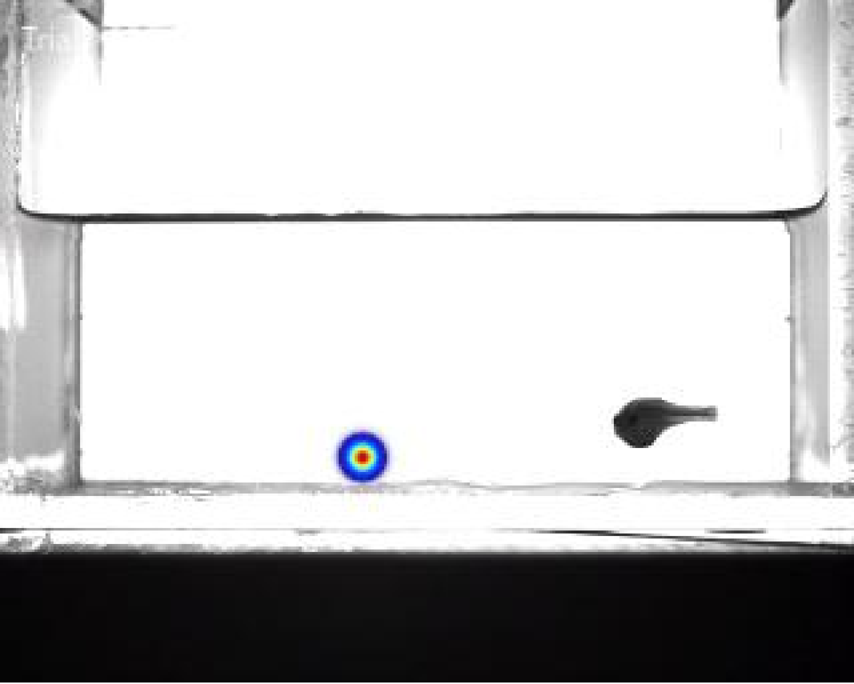

Trial 220

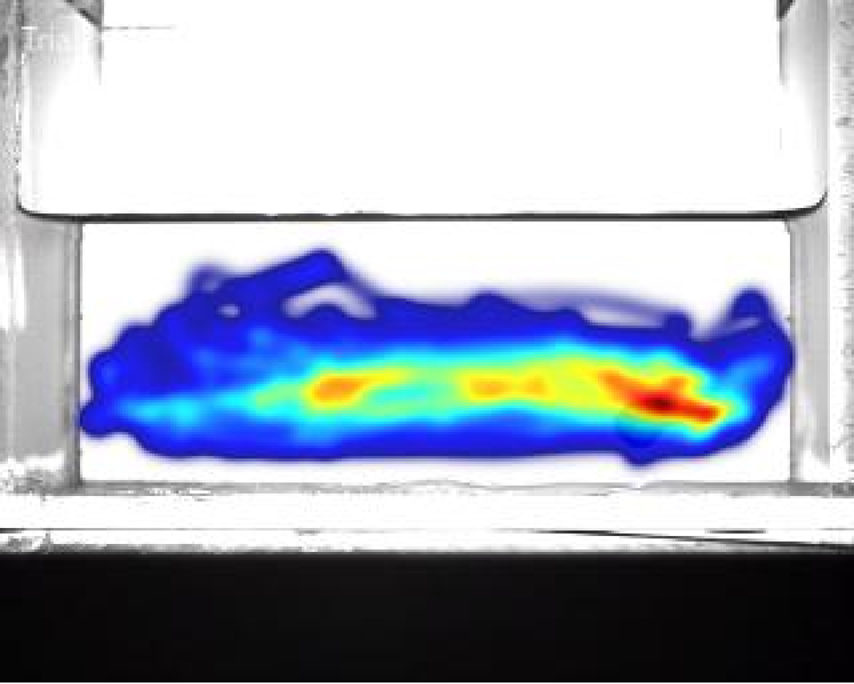

Trial 221

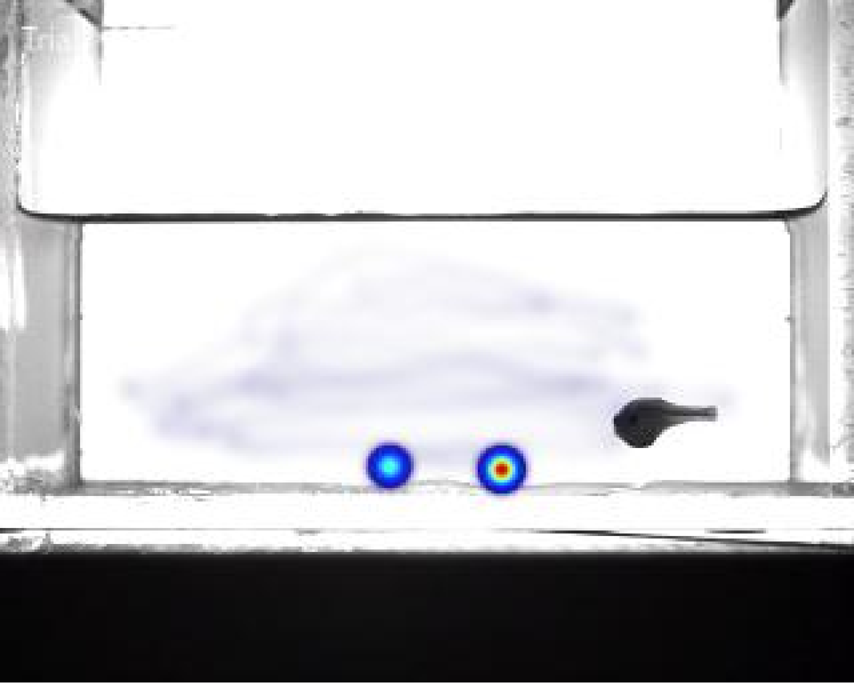

Trial 222

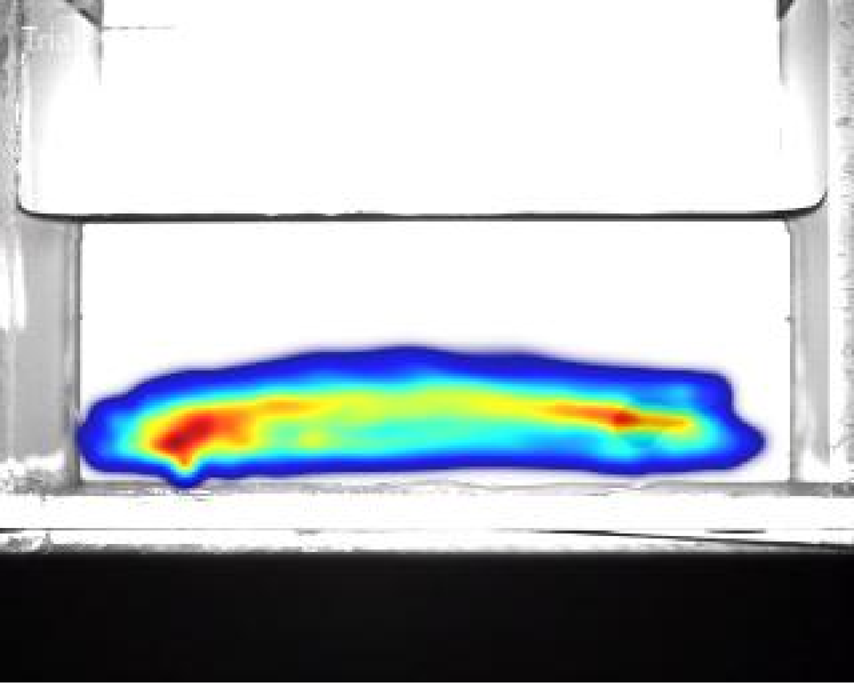

Trial 223

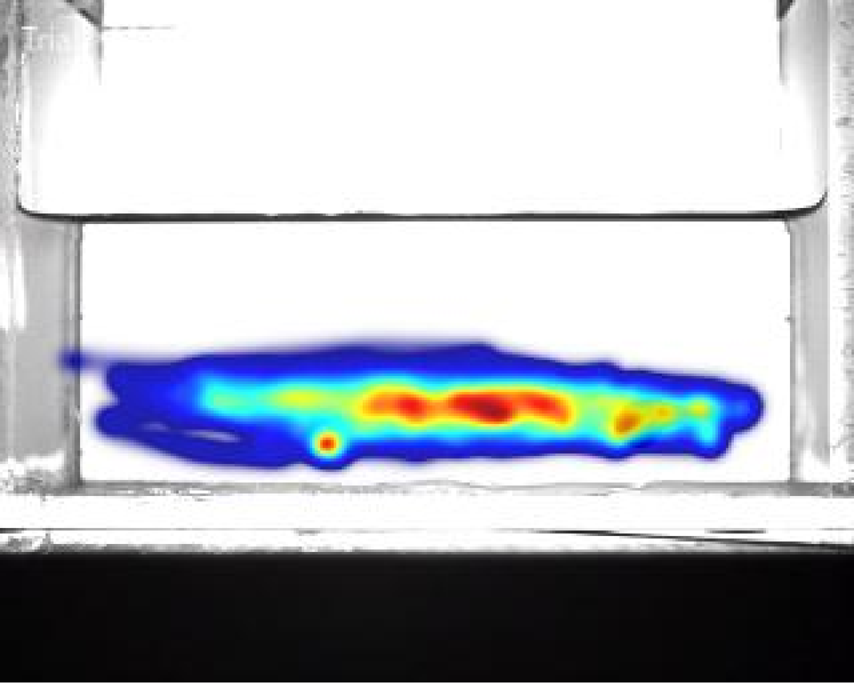

Trial 224

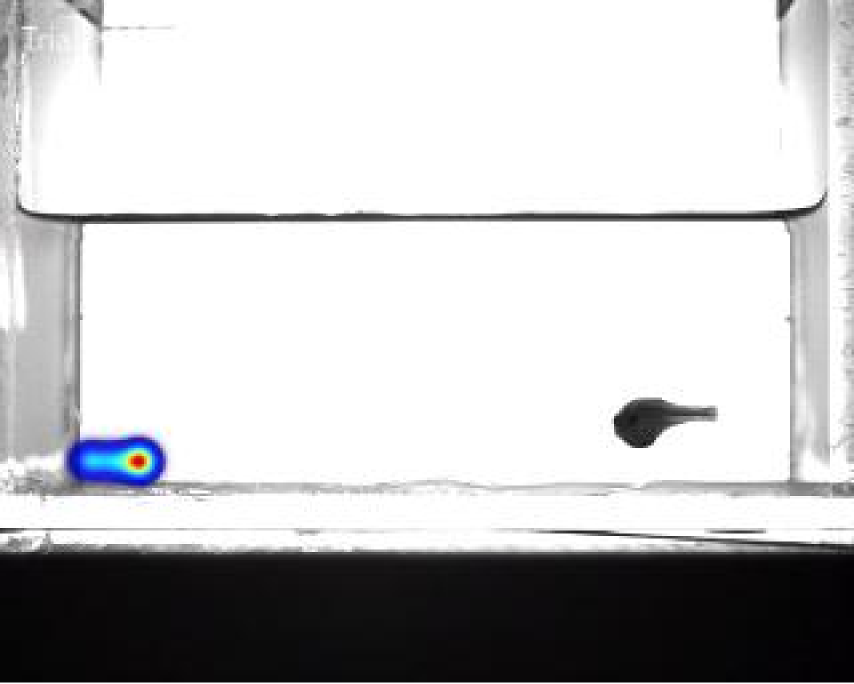

Trial 225

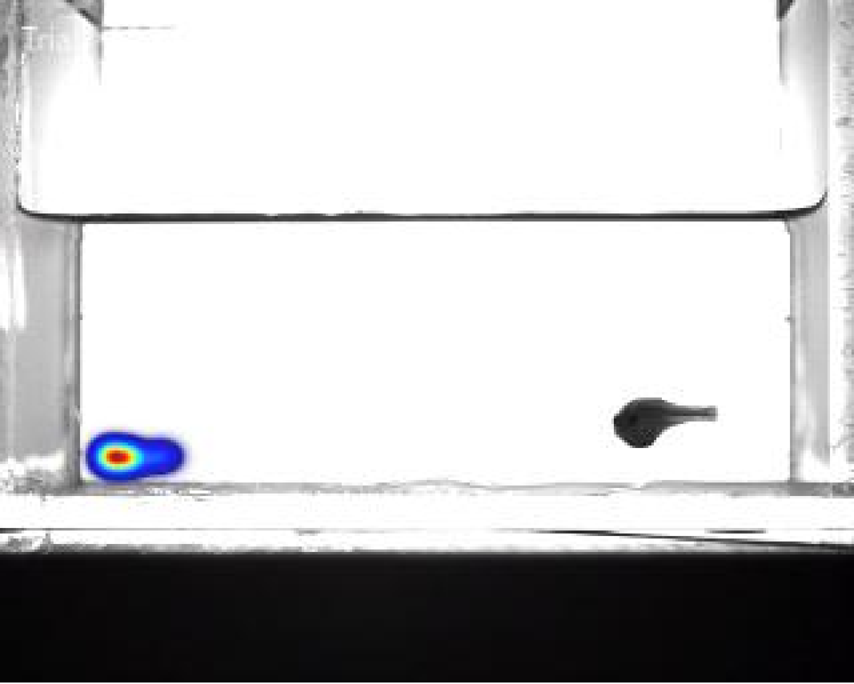

Trial 226

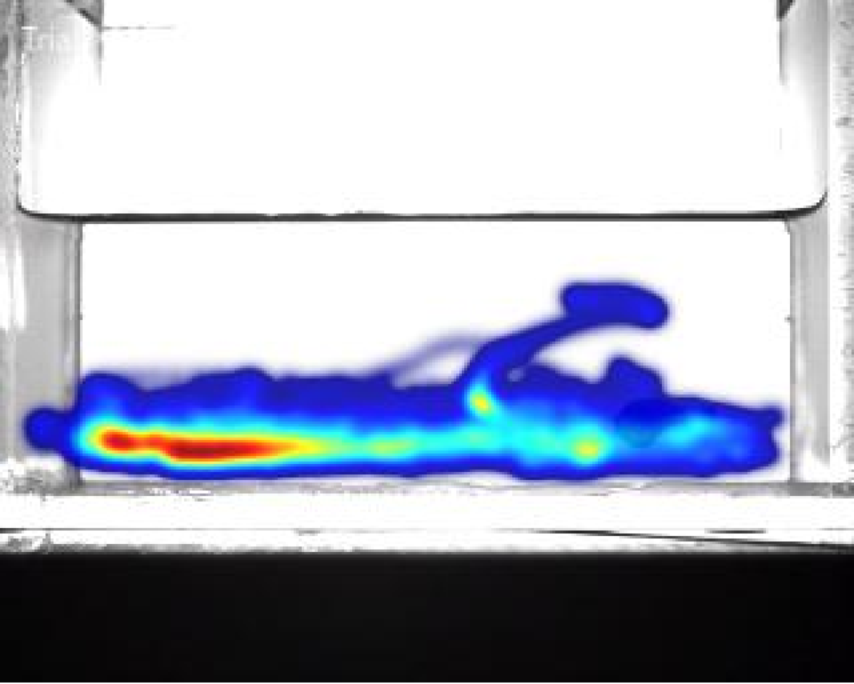

Trial 227

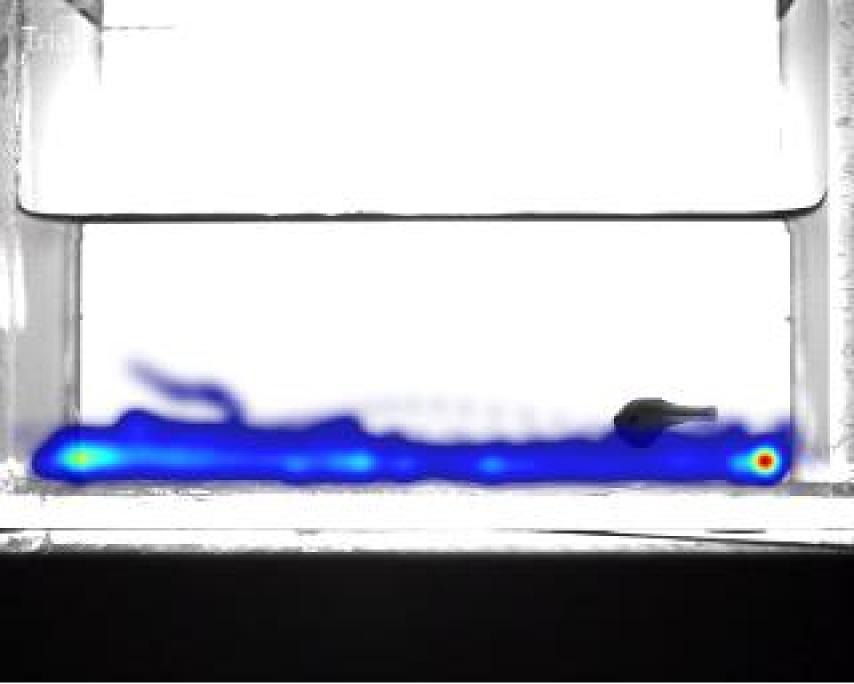

Trial 228

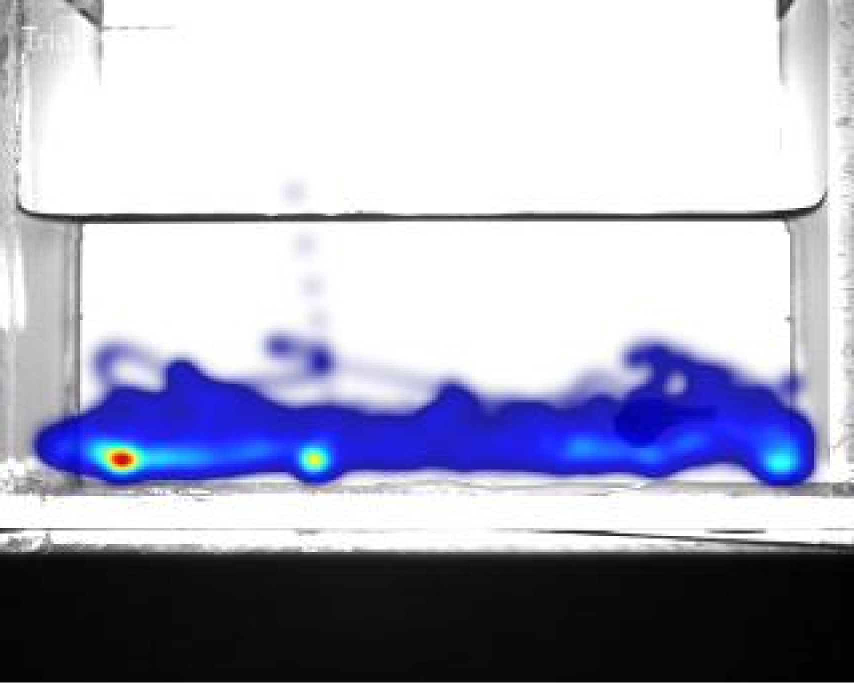

Trial 229

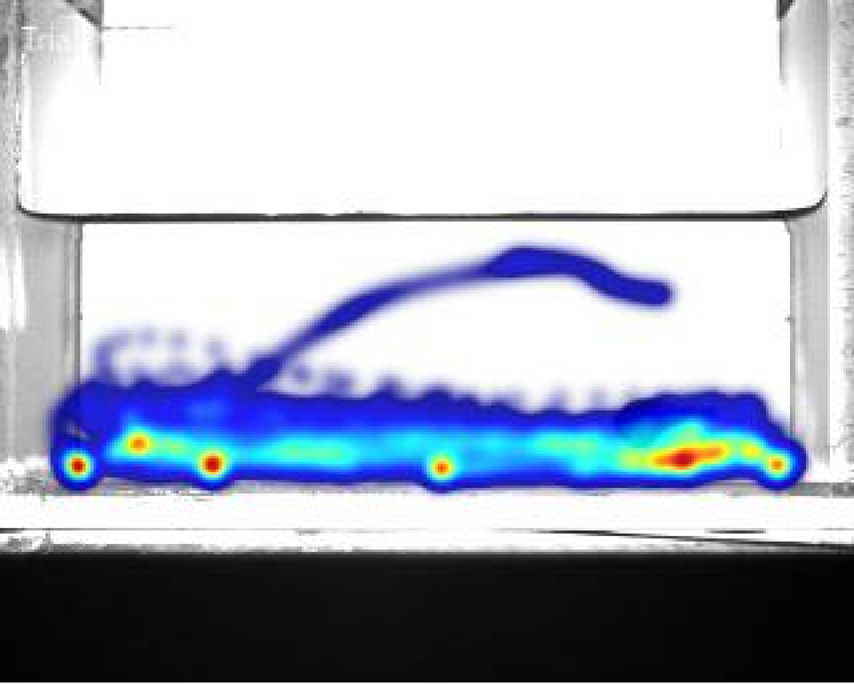

Trial 230

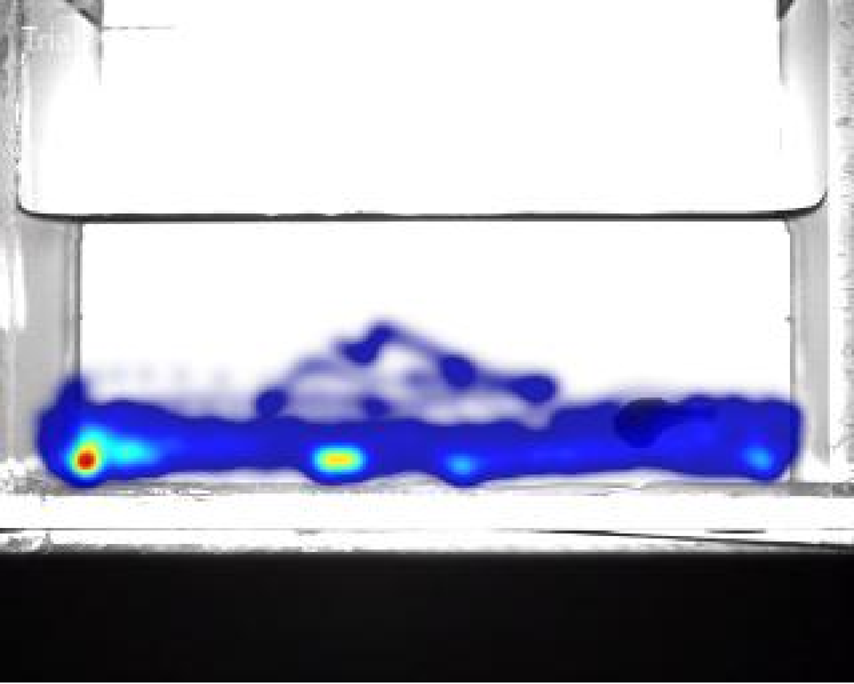

Trial 231

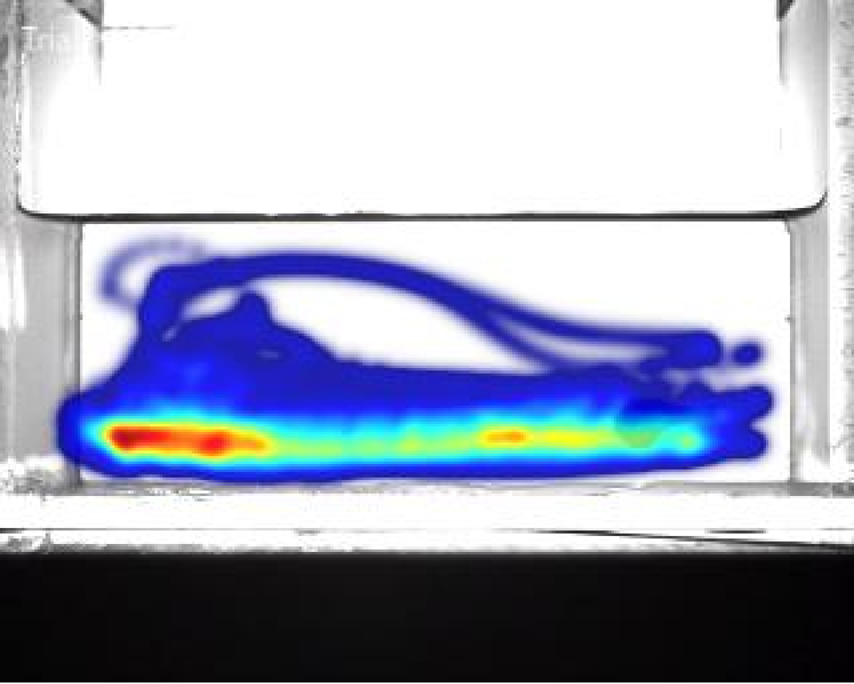

Trial 232

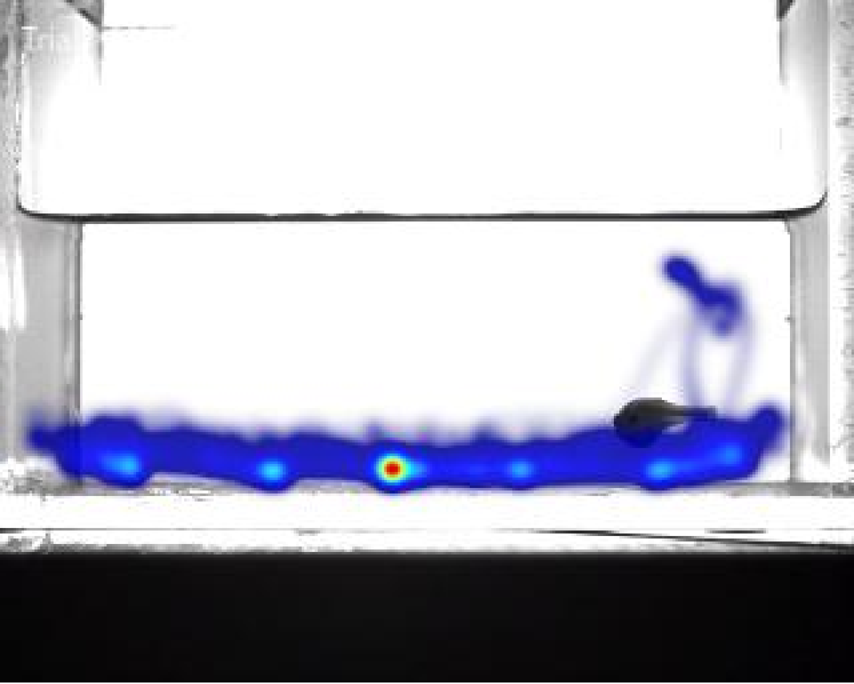

Trial 233

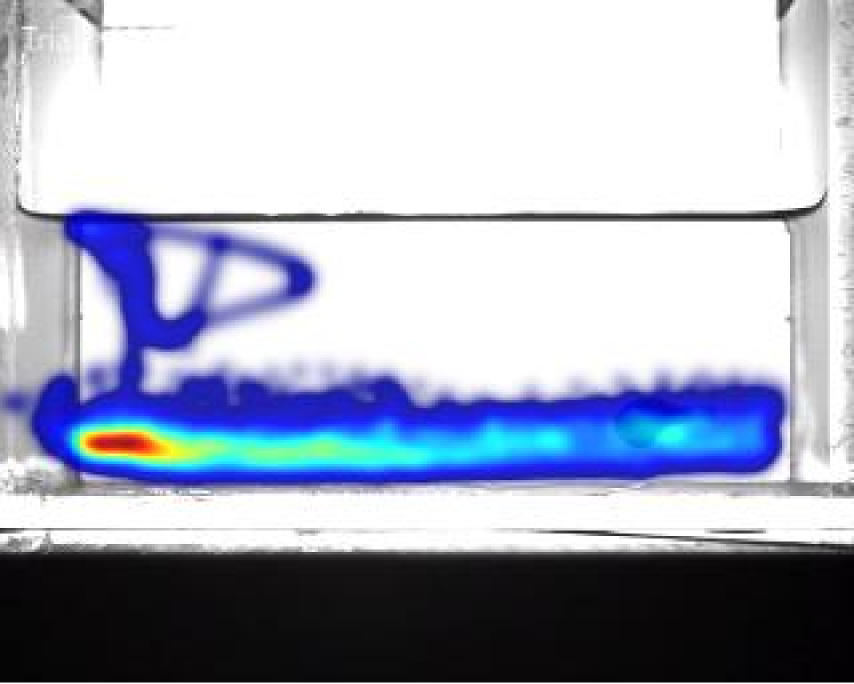

Trial 234

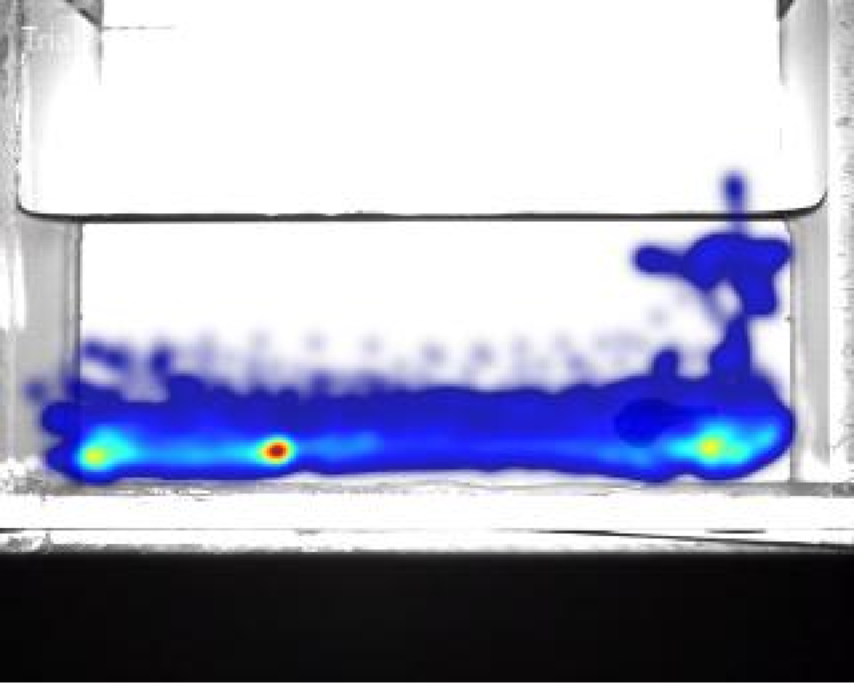

Trial 235

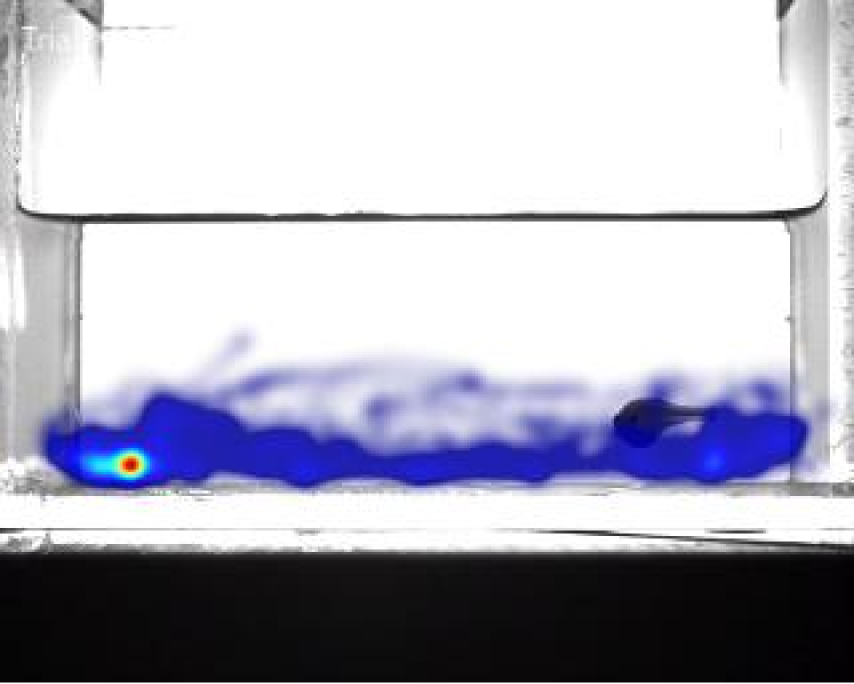

Trial 236

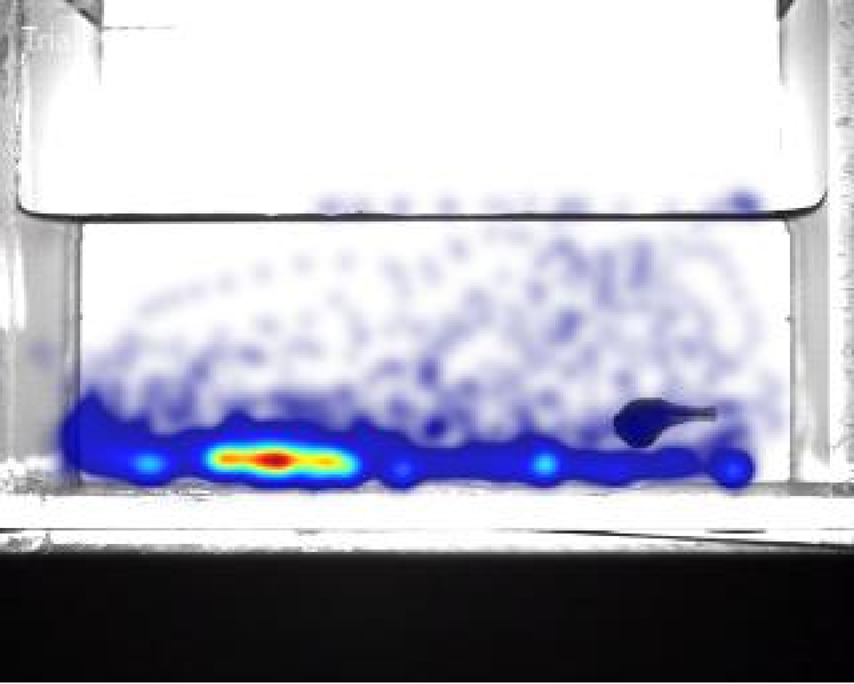

Trial 237
