## Supplementary material for "Developmental glucocorticoid excess latently sensitises preoptic neuroendocrine subpopulations to acute stress in adulthood": Supplementary_Data_7_MetaNeighbor_AUROC_heatmap.pdf

MetaNeighbor AUROC heatmap: zebrafish preoptic area clusters versus human hypothalamic clusters

Choi et al. Developmental glucocorticoid excess latently sensitises preoptic neuroendocrine

### MetaNeighbor AUROC: zebrafish POA clusters vs human hypothalamic clusters

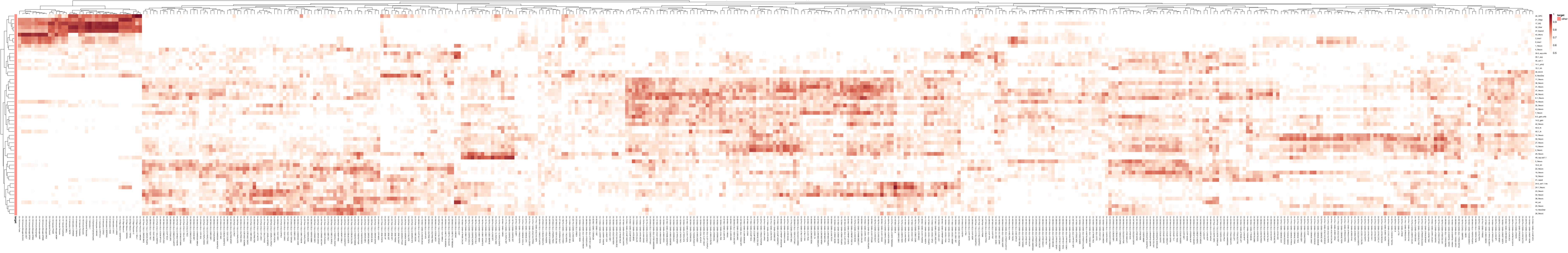
