## Supplementary Information for "Developmental glucocorticoid excess latently sensitises preoptic neuroendocrine subpopulations to acute stress in adulthood"

##### Contents



###### Supplementary Figures 1–20

Supplementary Fig. 1. Experimental models and sample preparation.

Supplementary Fig. 2. Overview of the analytical workflow.

Supplementary Fig. 3. UMAP-embedded cell clustering.

Supplementary Fig. 4. Molecular signature scores for canonical stress-response programmes across hNEN clusters.

Supplementary Fig. 5. Spatial distribution of the most strongly acute-stress-responsive hNEN clusters in the POA.

Supplementary Fig. 6. Expression of *fosab* in preoptic hNEN cluster SST-MR.

Supplementary Fig. 7. Co-localisation of *sst1.1* and *nr3c2* in the zebrafish preoptic area.

Supplementary Fig. 8. WGCNA module networks.

Supplementary Fig. 9. Volcano plots for differentially expressed genes (DEGs).

Supplementary Fig. 10. Expression patterns of *npffr2a* in the mesopreoptic area.

Supplementary Fig. 11. Motif enrichment analysis for differentially accessible regions (DARs).

Supplementary Fig. 12. Comparison of TF networks across acute stress-responsive hNEN clusters.

Supplementary Fig. 13. Co-influence network of top influential transcription factors.

Supplementary Fig. 14. Influential TF-to-target gene (TG) connectivity matrices.

Supplementary Fig. 15. CUT&RUN profiling of histone modifications in the mesopreoptic area.

Supplementary Fig. 16. qPCR analysis of candidate gene expression in the preoptic area.

Supplementary Fig. 17. Molecular, endocrine and behavioural effects of drug treatments.

Supplementary Fig. 18. Expression of the marker genes shared between SST-MR neurons and human hypothalamic cluster C4-283.

Supplementary Fig. 19. Expression of the kisspeptin receptor genes and *gpr139*.

Supplementary Fig. 20. Model: developmental glucocorticoid overexposure (dGC-OE) leaves a latent hypothalamic state that amplifies the cortisol response to acute stress.

###### Supplementary Tables 1–61 (separate Excel file, Supplementary_Tables_1-61.xlsx)

Supplementary Table 1. Libraries of the snMultiome experiment.

Supplementary Table 2. Sequencing metrics of the snMultiome libraries.

Supplementary Table 3. Short names of the hNEN clusters.

Supplementary Table 4. Editing efficiency of the F0 crispants.

Supplementary Table 5. Reported pharmacology of the tool compounds.

Supplementary Table 6. DEGs, DARs, nuclei and signature ranks of selected clusters.

Supplementary Table 7. Primers for qPCR.

Supplementary Table 8. Guide RNAs of the F0 crispants.

Supplementary Table 9. Primers for HRM genotyping of the F0 crispants.

*Supplementary Tables 10–61 (statistical analyses and robustness tests) are cited in the Supplementary Notes; all tables are in the Excel file, one sheet per table.*

###### Supplementary Notes 1–7

Supplementary Note 1. Statistical analysis of every structured panel (Supplementary Tables 10–44).

Supplementary Note 2. Robustness of WGCNA modules, network metrics and the differential-expression threshold (Supplementary Tables 45–51).

Supplementary Note 3. Basal (pre-LD) chromatin state: snATAC-seq of SST-MR (cluster 45:*sst1.1*+) and neighbouring clusters (Supplementary Tables 52 and 53).

Supplementary Note 4. Selection of transcription factors and of candidate effectors (Supplementary Tables 54 and 55).

Supplementary Note 5. Behavioural re-analysis of the novel-tank and looming recordings (Supplementary Tables 56–61).

Supplementary Note 6. Nuclei isolation.

Supplementary Note 7. In situ hybridisation chain reaction (HCR) in whole-mount adult zebrafish brains.

Supplementary References


#### Supplementary Data 1–21 (separate files)


Supplementary Data 1. Feature plots of marker-gene expression.

Supplementary Data 2. Coverage plots of chromatin accessibility at marker loci.

Supplementary Data 3. WGCNA modules.

Supplementary Data 4. GO enrichment of the aggregated gene sets (AGs).

Supplementary Data 5. Coverage plots of chromatin accessibility at DEG loci in SST-MR.

Supplementary Data 6. Swimming traces of individual fish.

Supplementary Data 7. MetaNeighbor AUROC heatmap.

Supplementary Data 8. Cluster markers (workbook).

Supplementary Data 9. WGCNA modules (workbook).

Supplementary Data 10. Module Venn diagrams and GO enrichment (workbook).

Supplementary Data 11. DEGs and DARs (workbook).

Supplementary Data 12. Influential TFs and their targets (workbook).

Supplementary Data 13. Influential TF modules (workbook).

Supplementary Data 14. TF–DEG network (workbook).

Supplementary Data 15. CUT&RUN results (workbook).

Supplementary Data 16. Candidate effector genes (workbook).

Supplementary Data 17. Behaviour tests (workbook).

Supplementary Data 18. Animal values of Fig. 5d–f (workbook).

Supplementary Data 19. MetaNeighbor correspondence (workbook).

Supplementary Data 20. DEG and DAR signature ranks (workbook).

Supplementary Data 21. Differential-expression thresholds (workbook).

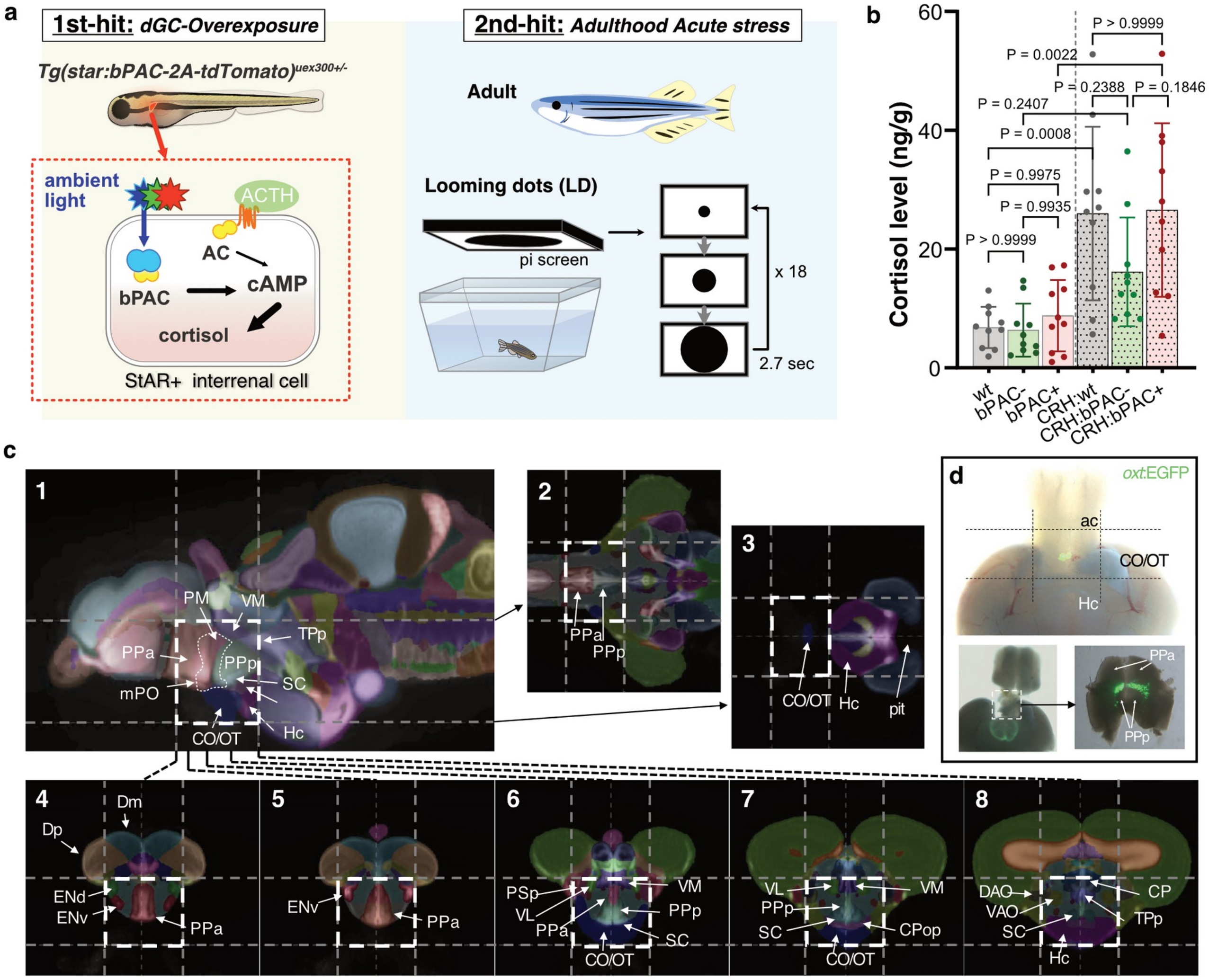



**Supplementary Fig. 1. Experimental models and sample preparation.** **a** Double-hit paradigm and workflow. First hit: developmental glucocorticoid overexposure (dGC-OE) by activation of *Beggiatoa* photoactivated adenylyl cyclase (bPAC) during daytime throughout larval and juvenile development (Choi et al., 2024). Second hit: looming-dot (LD) presentation using a screen placed above the tank in adulthood. **b** Whole-body cortisol without CRH or 20 min after CRH administration (n = 10 per group; bars, mean; error bars, SD; dots, animals). Two-way ANOVA (genotype x CRH) with Tukey's comparisons of the six groups; adjusted P values are shown (Supplementary Note 1.3). The response to CRH did not differ significantly between genotypes (interaction $p = 0.27$). **c** A map of the adult zebrafish preoptic area, redrawn based on the Adult Zebrafish Brain atlas (Kenney et al., 2021; http://azba.wayne.edu/): sagittal plane of the medial brain (1), horizontal planes (2, 3) and coronal planes (4-8). The mesopreoptic area (mPO), spanning the posterior PPa, the anterior PPp and the PM, is indicated on the sagittal plane (1); the atlas does not delineate this domain, and mPO is used as a descriptive term (see main text). PPa, parvocellular preoptic nucleus (anterior part); PPp, parvocellular preoptic nucleus (posterior part); PM, magnocellular preoptic nucleus; SC, suprachiasmatic nucleus; CPop, supraoptic commissure; CO/OT, optic chiasm/optic tract; Hc, caudal zone of periventricular hypothalamus; ENv, entopeduncular nucleus (ventral part); ENd, entopeduncular nucleus (dorsal part); Dp, posterior zone of dorsal telencephalon; Dm, medial zone of dorsal telencephalon; PSp, parvocellular superficial pretectal nucleus; VL, ventrolateral thalamic nucleus; VM, ventromedial thalamic nucleus; TPp, periventricular nucleus of posterior tuberculum; DAO, dorsal accessory optic nucleus; VAO, ventral accessory optic nucleus; CP, central posterior thalamic nucleus; pit, pituitary. **d** Representative dissected POA tissue from the $Tg(oxt:EGFP)_{wz01}$ line; EGFP marks part of the mPO. ac, anterior commissure.

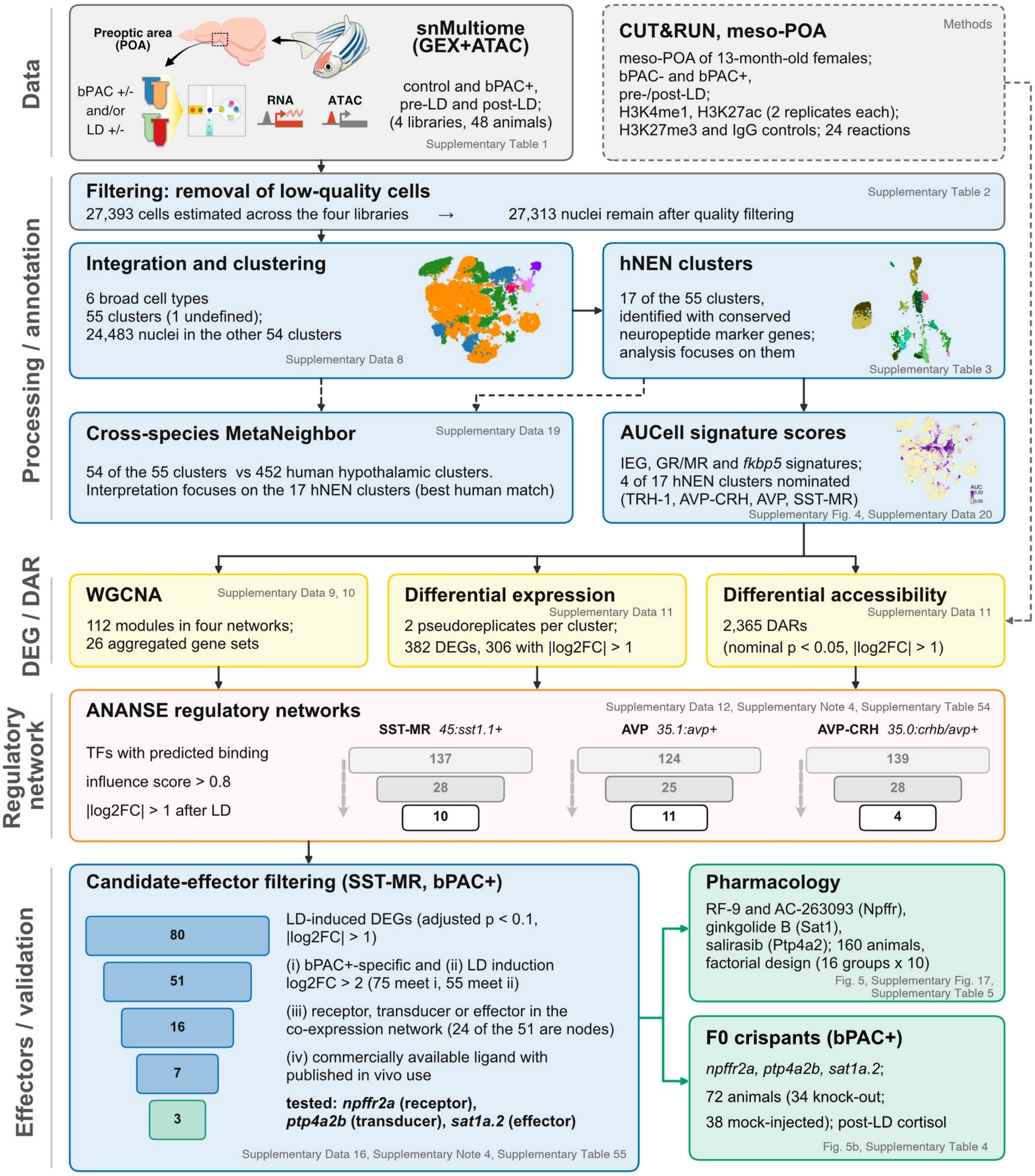



**Supplementary Fig. 2. Overview of the analytical workflow.** Four snMultiome libraries: control and bPAC+, pre-LD and post-LD; 12 animals pooled per library were processed with Cell Ranger ARC (27,393 cells estimated by Cell Ranger across the four libraries, Supplementary Table 2), filtered (27,313 nuclei after removal of low-quality cells), integrated (Harmony) and clustered (55 clusters in Supplementary Data 8, including one undefined cluster; 17 of them hNEN clusters, whose identity can be settled with neuropeptide marker genes that are well conserved in vertebrates, and on which the analysis focuses). Cross-species MetaNeighbor analysis compared the 54 clusters other than the undefined cluster (24,483 nuclei) with 452 human hypothalamic clusters (Supplementary Data 19), and the results were interpreted for the hNEN clusters. Signature scoring (AUCell: IEG, GR/MR, *fkbp5*) nominated 4 of 17 hNEN clusters. Pseudobulk profiles of each cluster and library (54 clusters per library) were analysed by WGCNA (112 modules in four networks, 26 aggregated gene sets), and pseudobulk profiles of two pseudoreplicates per cluster and library by differential expression (382 DEGs in Supplementary Data 11, 306 of them with $|\text{log2FC}| > 1$) and differential accessibility (2,365 DARs at nominal $p < 0.05$ and $|\text{log2FC}| > 1$). In parallel, CUT&RUN of the mesopreoptic area (H3K4me1 and H3K27ac in two replicates each, with H3K27me3 and IgG controls; bPAC- and bPAC+, pre-LD and post-LD; 24 reactions) was sequenced to test for a pre-existing chromatin state (Supplementary Fig. 15, Supplementary Data 15); before LD, 0.11% of the H3K4me1 and 0.08% of the H3K27ac peaks differed between genotypes. ANANSE networks were built for three clusters; 137, 124 and 139 TFs were tested, 28, 25 and 28 passed the influence-score filter and 10, 11 and 4 passed the expression filter (SST-MR, AVP and AVP-CRH; clusters 45:*sst1.1*+, 35.1:*avp*+ and 35.0:*crhb*/*avp*+). Candidate effectors for pharmacology were selected from 80 acute stress-responsive DEGs by four criteria, leaving 7 candidates, of which three were tested pharmacologically in a 160-animal factorial design and by F0 disruption of the three genes (86 knock-out and 38 mock-injected animals; Fig. 5b). Counts at each step are given in Supplementary Note 4.

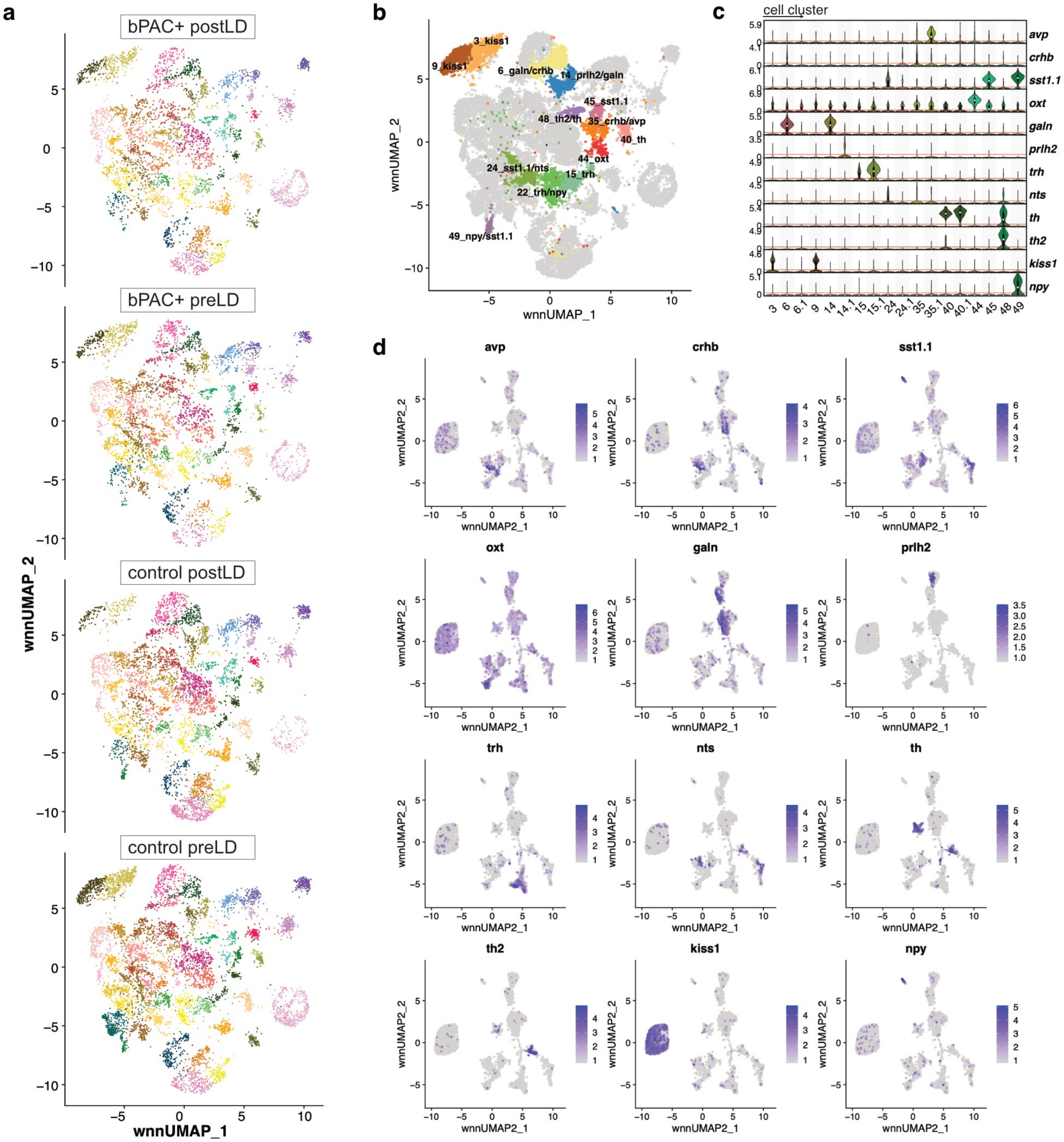


**Supplementary Fig. 3. UMAP-embedded cell clustering.** **a** UMAP embeddings of single-nucleus profiles based on integrated RNA and ATAC Multiome data for POA cells, shown by conditions. **b** UMAP of hypothalamic neuroendocrine neuron (hNEN) populations in the zebrafish POA. **c** Expression of neuropeptide marker genes across hNEN clusters. **d** Neuropeptide gene expression patterns projected onto UMAP space.

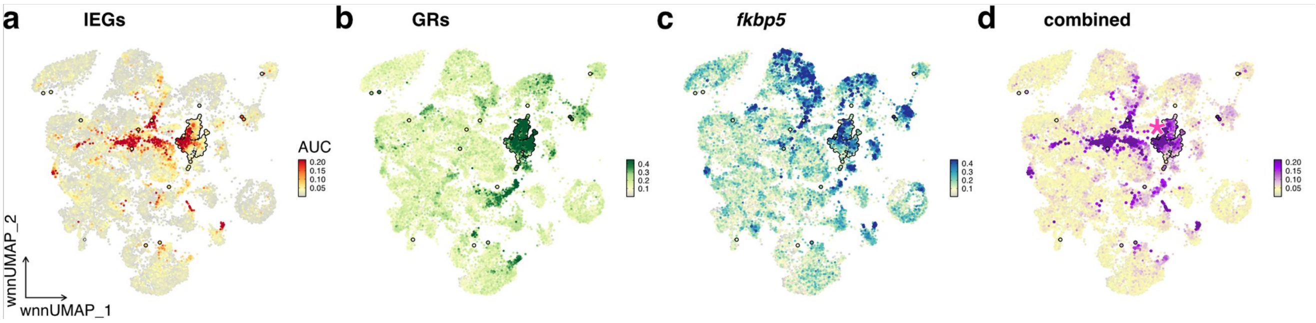



**Supplementary Fig. 4. Molecular signature scores for canonical stress-response programmes across hNEN clusters.** AUC scores for **a** immediate-early genes (IEGs), **b** GC receptor genes (*nr3c1* and *nr3c2*), **c** GC responsive marker (*fkbp5*), and **d** a composite score integrating all three signatures, projected onto wnnUMAP. hNEN clusters that consistently score highly across all three signatures are outlined in a–d and marked with a magenta asterisk in (d).

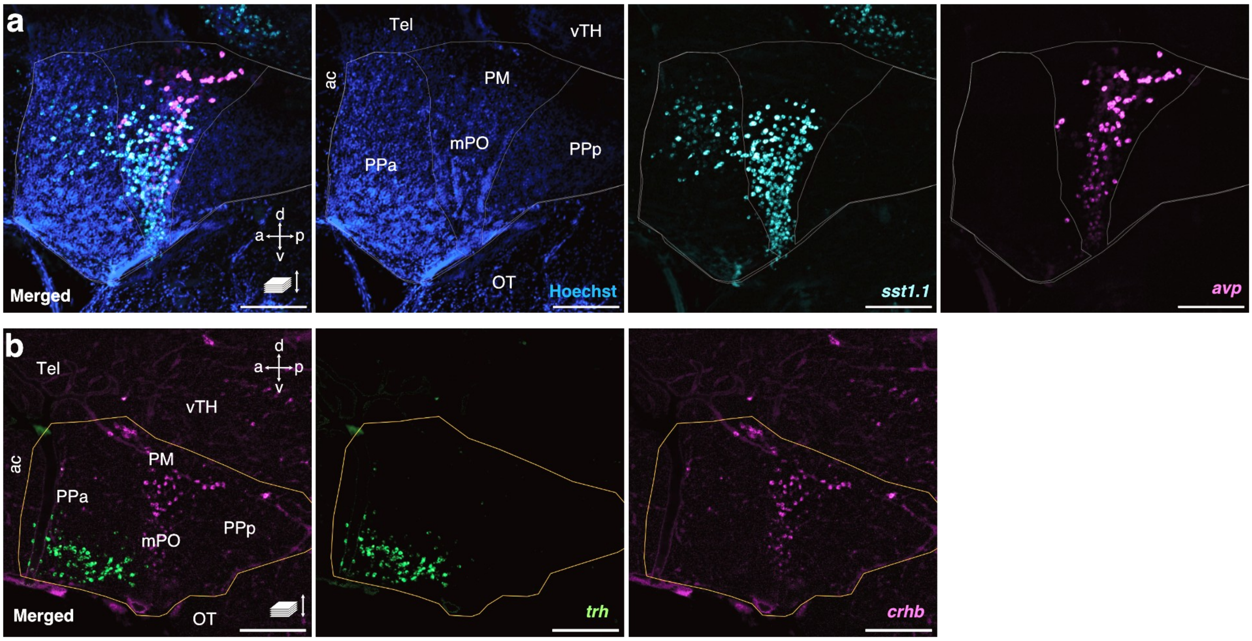



**Supplementary Fig. 5. Spatial distribution of the most strongly acute-stress-responsive hNEN clusters in the POA.** Maximum intensity projection (MIP) images of the adult zebrafish preoptic area showing **a** *sst1.1* (cyan) and *avp* (magenta) with Hoechst nuclear counterstain (blue), and **b** *trh* (green) and *crhb* (magenta). Scale bar: 100 µm. Anatomical abbreviations: ac, anterior commissure; OT, optic tract; Tel, telencephalon; vTH, ventral thalamus; PPa, anterior preoptic parvocellular nucleus; PPp, posterior preoptic parvocellular nucleus; PM, preoptic magnocellular nucleus; mPO, mesopreoptic area.

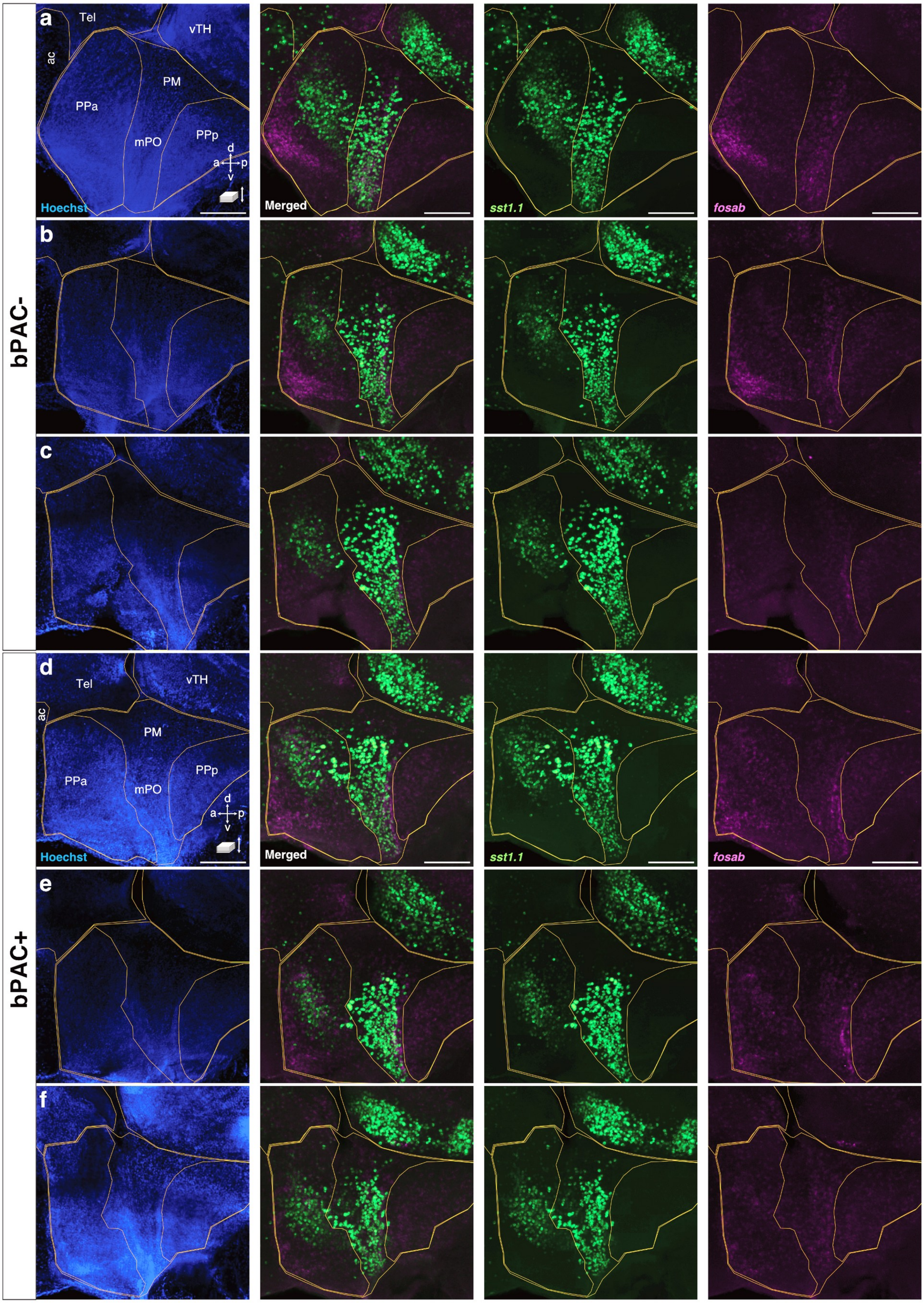


**Supplementary Fig. 6. Expression of *fosab* in preoptic hNEN cluster SST-MR.** Maximum intensity projection (MIP) images of the adult zebrafish preoptic area showing *sst1.1* (green) and *fosab* (magenta) with Hoechst nuclear counterstain (blue). **a–c** Control group (bPAC-). **d–f** dGC-OE group (bPAC+). Scale bar: 100 µm. Anatomical abbreviations: ac, anterior commissure; Tel, telencephalon; vTH, ventral thalamus; PPa, anterior preoptic parvocellular nucleus; PPp, posterior preoptic parvocellular nucleus; PM, preoptic magnocellular nucleus; mPO, mesopreoptic area.

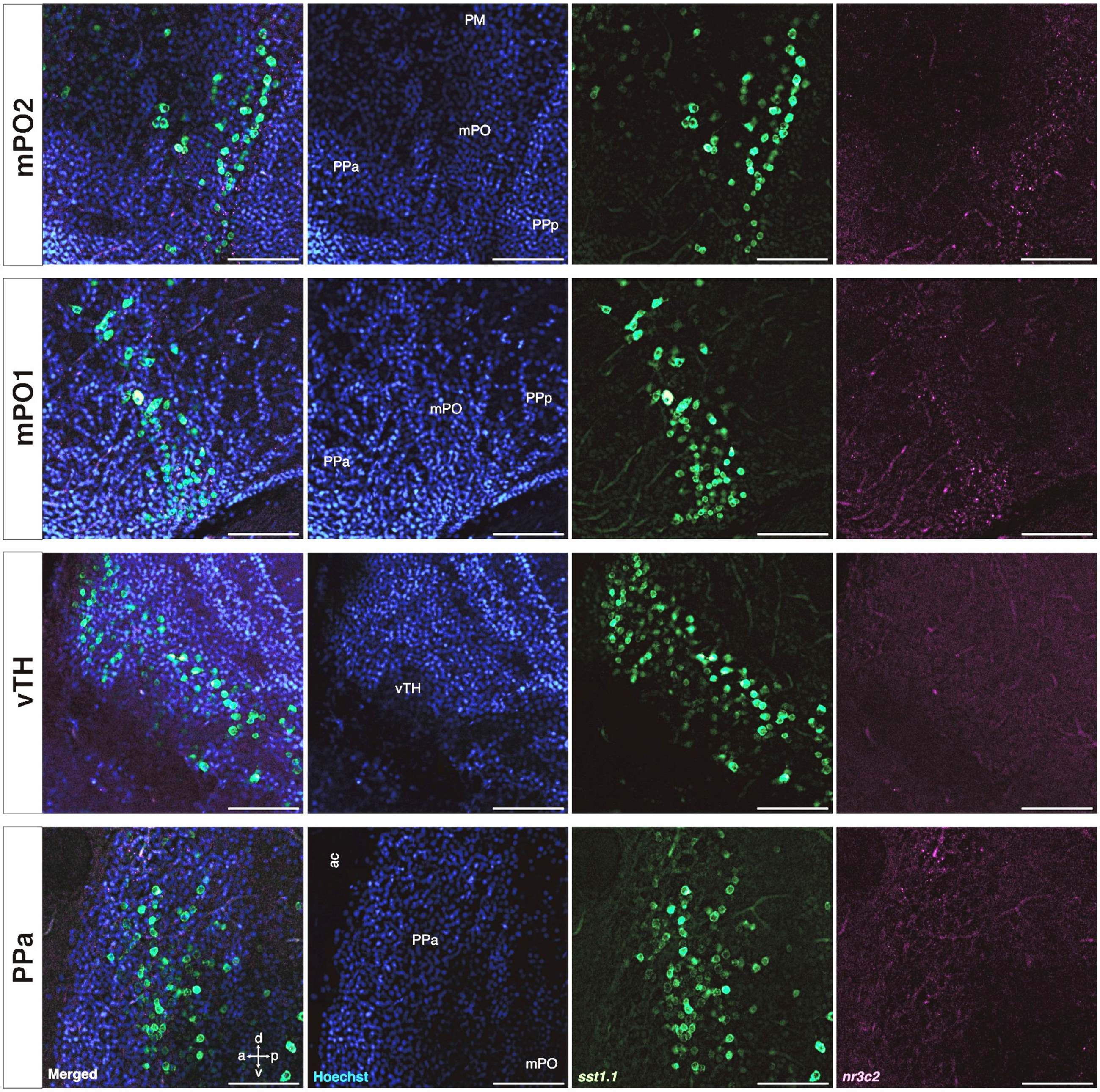


**Supplementary Fig. 7. Co-localisation of *sst1.1* and *nr3c2* in the zebrafish preoptic area.** Maximum intensity projection (MIP) images of the adult zebrafish preoptic area showing *sst1.1* (green) and *nr3c2* (magenta) with Hoechst nuclear counterstain (blue). Scale bar: 100 µm. Rows, imaged regions (mPO2, mPO1, vTH and PPa). Anatomical abbreviations: ac, anterior commissure; vTH, ventral thalamus; PPa, anterior preoptic parvocellular nucleus; PPp, posterior preoptic parvocellular nucleus; PM, preoptic magnocellular nucleus; mPO, mesopreoptic area; mPO1 and mPO2, its ventral and middle parts, as in Fig. 2i.

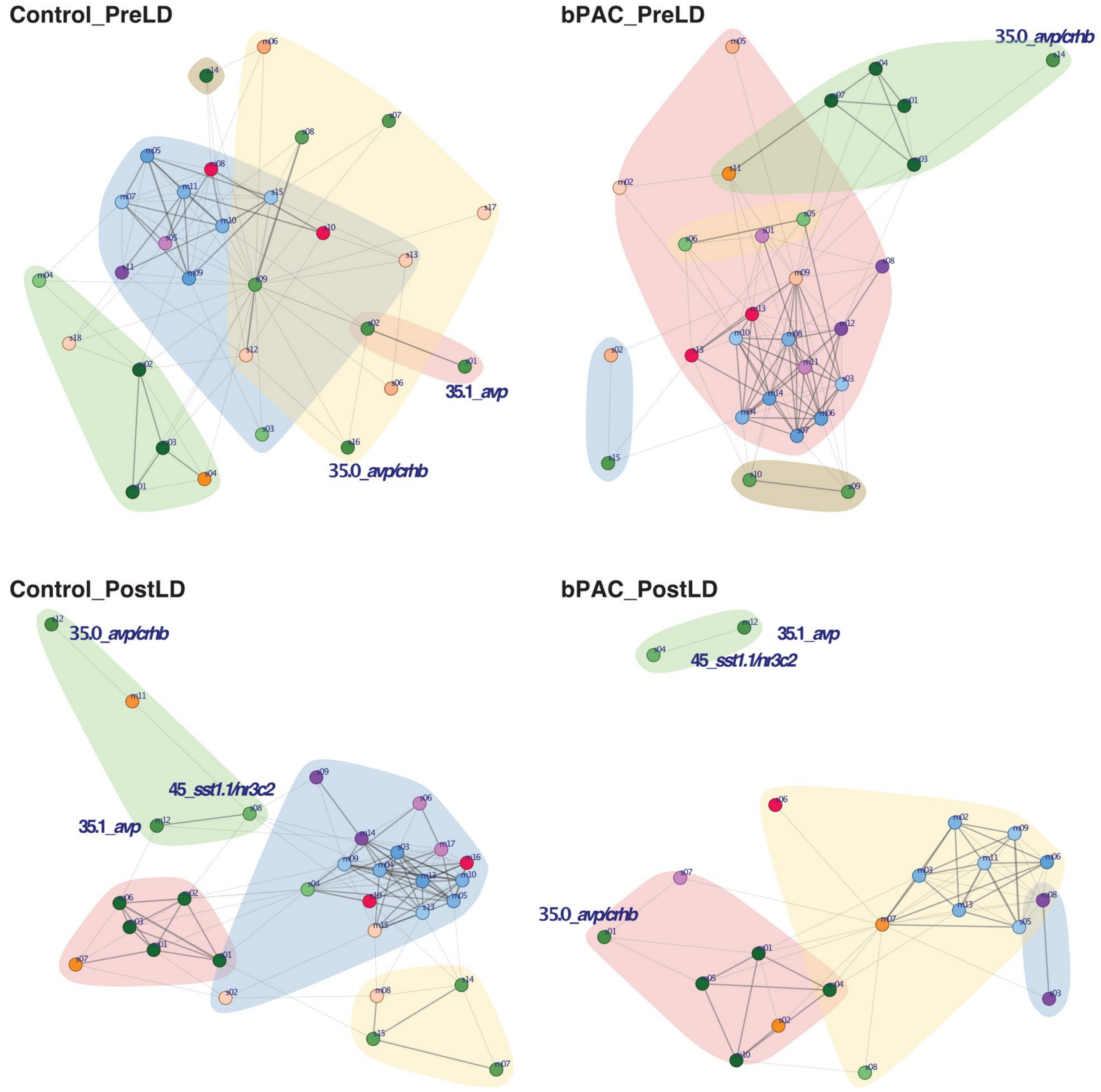


**Supplementary Fig. 8. WGCNA module networks.** Module-wise networks for each condition, where nodes represent co-expression modules and edges denote their connections. Edge width is proportional to the frequency of a given module-module connection across analyses, and shaded areas indicate module communities. WGCNA modules are categorised as 'specific (s)' or 'mixed (m)' based on their expression patterns across clusters: a module is classified as 's' if only one cluster exhibits an upper-quartile expression value exceeding the threshold (value > (1.5 × standard deviation) + mean), and as 'm' if two or more clusters exceed this threshold. Detailed module information for each node is provided in Supplementary Data 9.

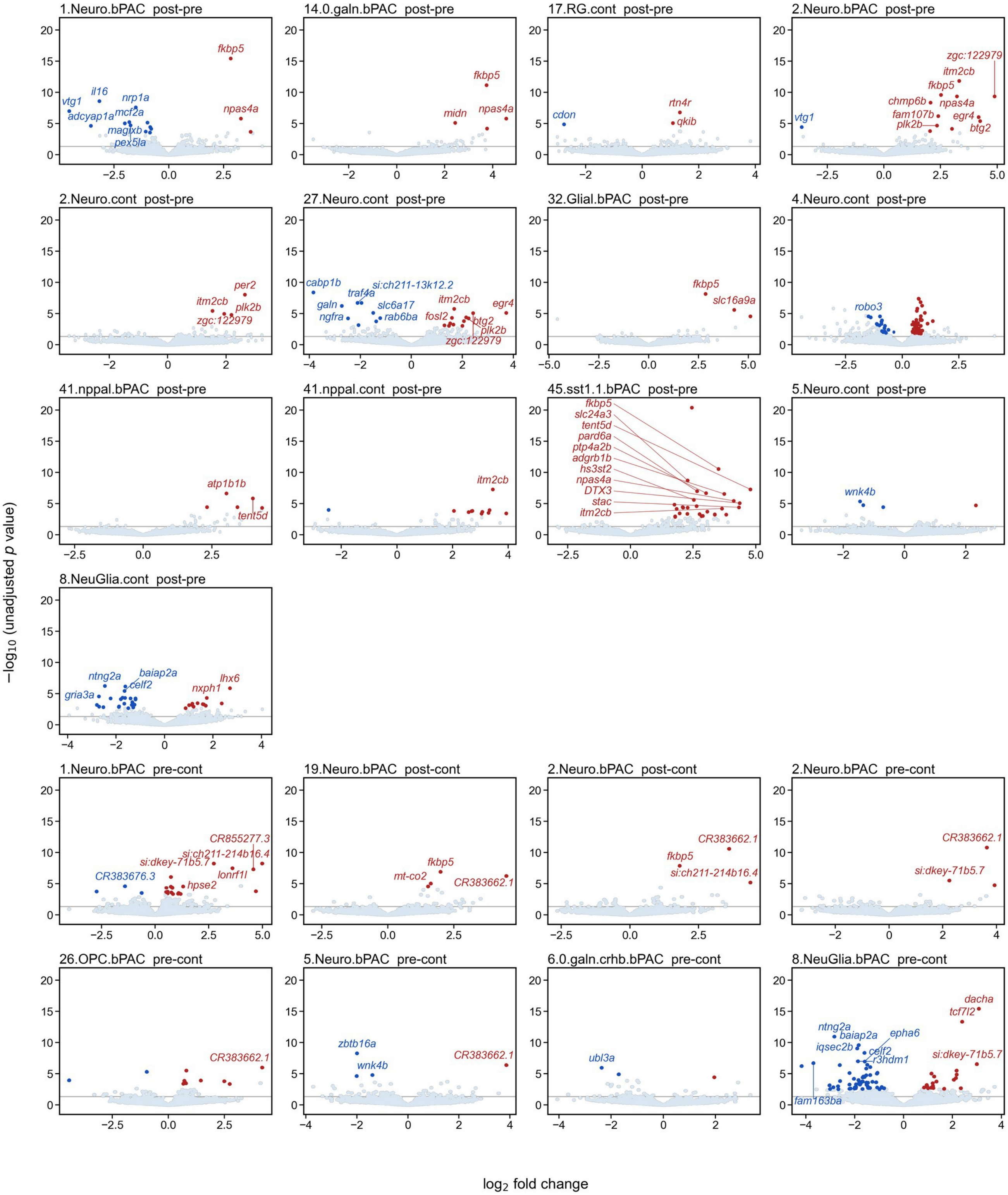


**Supplementary Fig. 9. Volcano plots for differentially expressed genes (DEGs).** Comparisons with at least three DEGs (adjusted $p < 0.1$ and $|\log_2 FC| > \log_2(1.5)$; Supplementary Data 11) are shown: post-LD versus pre-LD (post-pre) and bPAC+ versus control ("-cont"). x axis, $\log_2$ fold change; y axis, $-\log_{10}$ unadjusted p value; grey line, unadjusted $p = 0.05$. In all panels, genes with adjusted $p < 0.1$ are coloured (red, higher; blue, lower), including a few below the fold-change threshold of Supplementary Data 11. Selected genes with adjusted $p \leq 0.05$ are named.

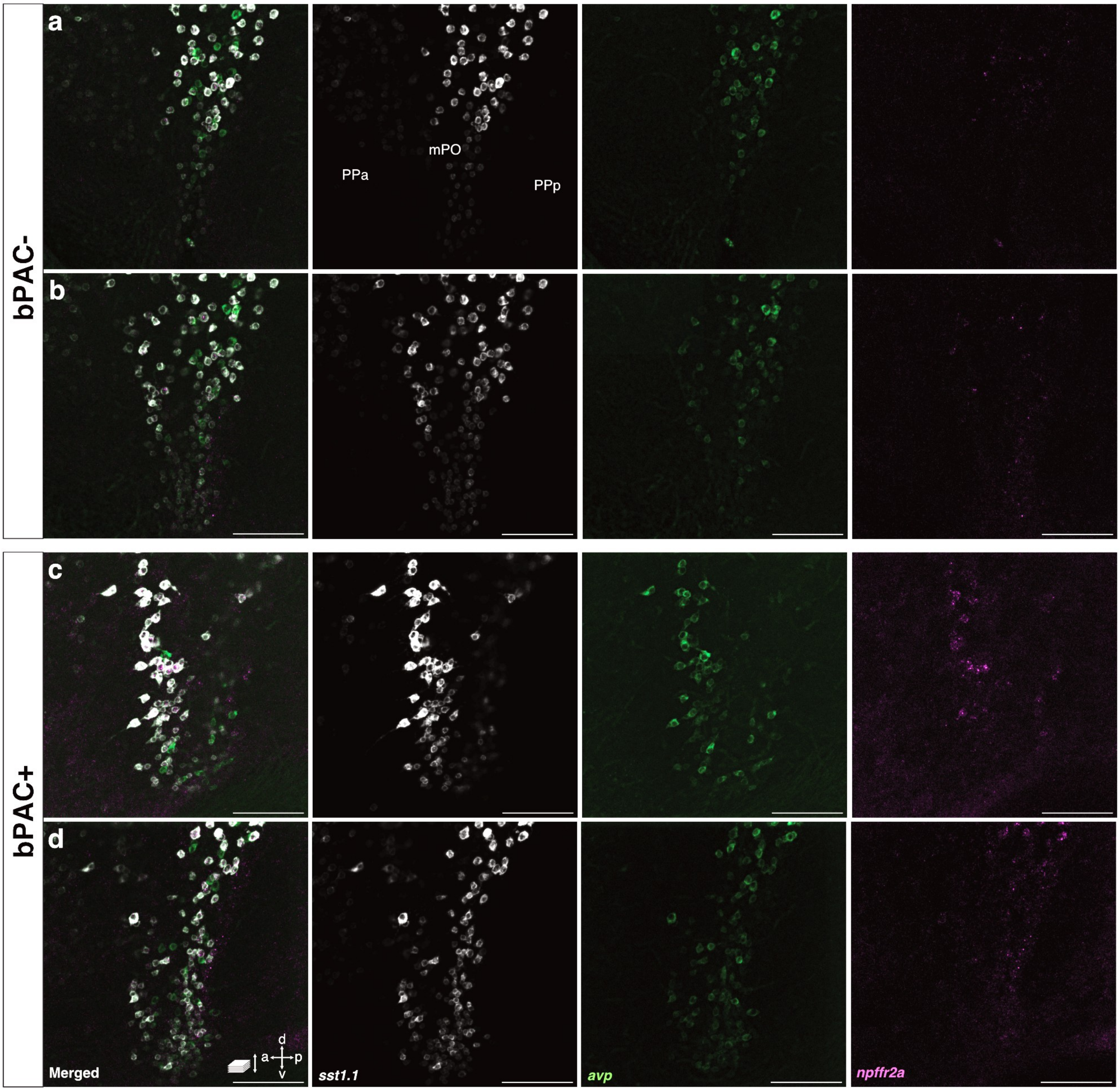



**Supplementary Fig. 10. Expression patterns of *npffr2a* in the mesopreoptic area.** Maximum intensity projection (MIP) images of the adult zebrafish mesopreoptic area (mPO) showing *sst1.1* (grey), *avp* (green), and *npffr2a* (magenta). **a,b** bPAC- fish (control). **c,d** bPAC+ fish (dGC-OE). Scale bar: 50 µm. Anatomical abbreviations: PPa, anterior preoptic parvocellular nucleus; PPp, posterior preoptic parvocellular nucleus; mPO, mesopreoptic area.

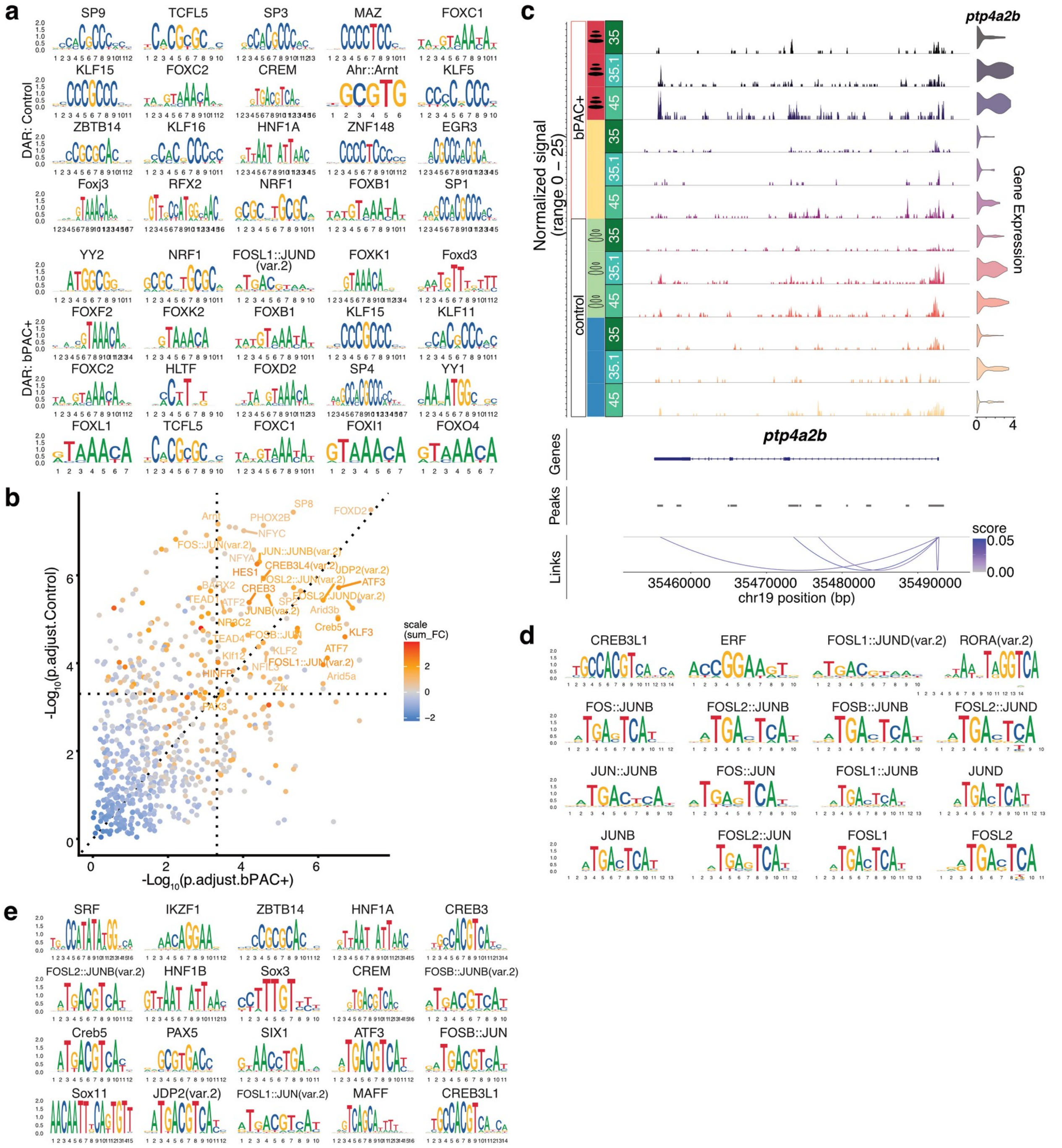



**Supplementary Fig. 11. Motif enrichment analysis for differentially accessible regions (DARs).** **a,b** Enrichment of transcription factor (TF) binding motifs (JASPAR 2020) in the DARs of SST-MR (cluster 45:sst1.1+) that gained more accessibility after LD (logistic regression, $p < 0.025$, detected in more than 20% of the nuclei of the group), in control and in bPAC+ fish (Signac FindMotifs; Benjamini-Hochberg adjusted p values). **a** Logos of the 20 most significantly enriched motifs in the DARs of control fish (top) and bPAC+ fish (bottom). **b** Comparison of the two sets. Each dot is one motif, plotted by its –log10 adjusted p value in the DARs of bPAC+ fish (x axis) and control fish (y axis). Dotted lines mark an adjusted *p* of 0.0005 and equal significance in both sets. Colour shows the standardised sum of the fold enrichments in both sets. Labelled motifs have an adjusted *p* below 0.0005 in both sets and a sum of fold enrichments in the upper quartile. **c** Chromatin accessibility at the *ptp4a2b* locus (chr19) in AVP-CRH (35), AVP (35.1) and SST-MR (45) cells of the four libraries (from top: bPAC+ post-LD, bPAC+ pre-LD, control post-LD, control pre-LD; normalised ATAC signal, range 0–25). Right, *ptp4a2b* RNA expression. Below, gene model, peaks and peak–gene links (score). **d** Predicted TF binding sites within a distal regulatory element at the 3' region of *ptp4a2b* (chr19:35,455,566–35,456,319); these motifs correspond to TFs expressed in SST-MR (cluster 45:sst1.1+). **e** Predicted enriched TF binding motifs in the DARs on IEG loci (*fosaa, fosab, fosb, itm2cb, egr1, fosl2*; 23 DARs, Supplementary Data 11): logos of the 20 motifs with the lowest adjusted p values (all below 0.05).

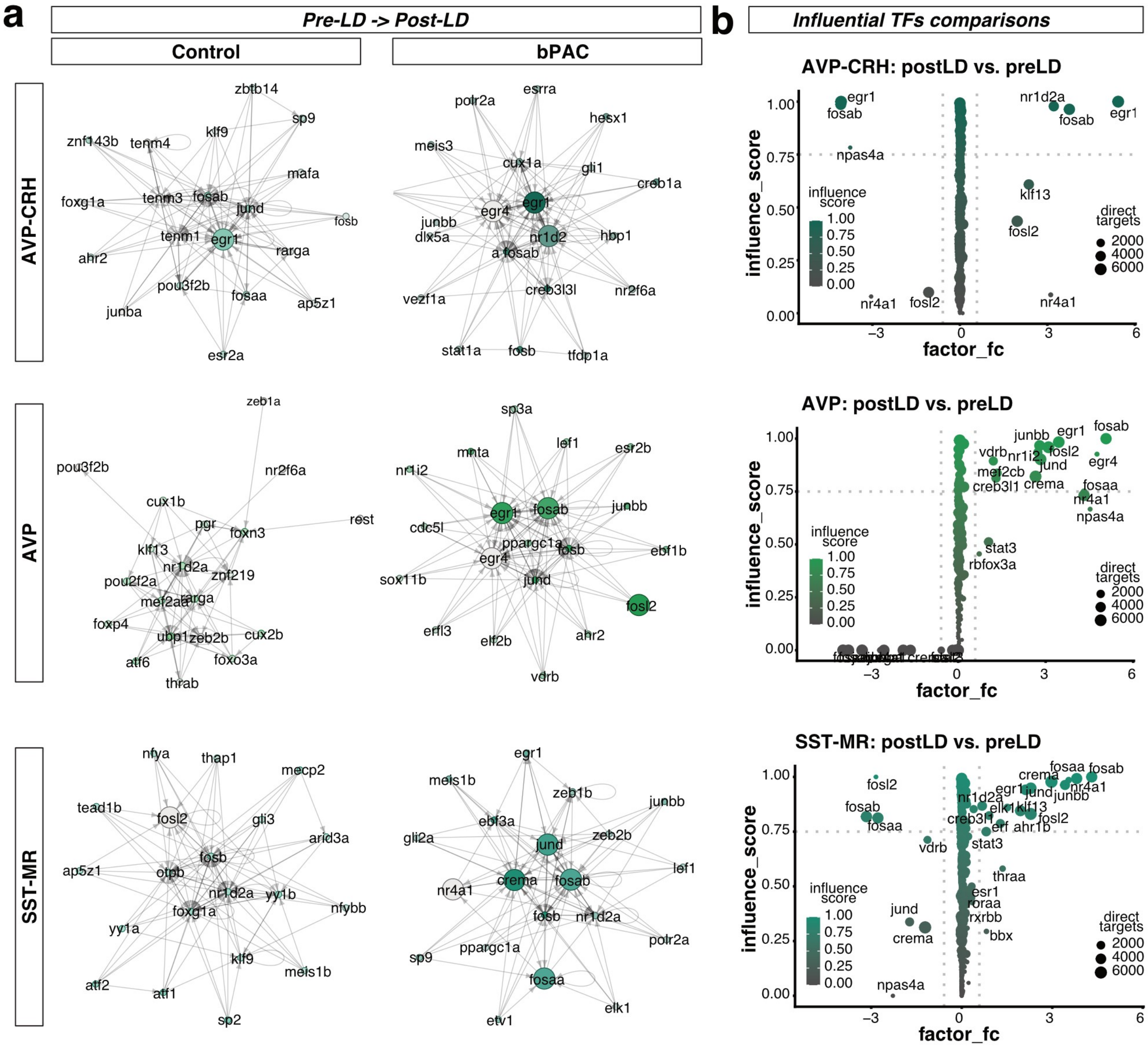


**Supplementary Fig. 12. Comparison of TF networks across acute stress-responsive hNEN clusters.** Most influential transcription factors (IFs) inferred from the regulatory networks of the three most acute-stress-responsive clusters, revealing differences in network architecture between control and bPAC+ fish. **a** TF network transitions following LD exposure in control and dGC-OE groups. **b** TF network comparisons for the three most acute-stress-responsive clusters. Factor FC: expression fold change for each TF; influence score: a composite metric quantifying TF importance in driving gene expression changes (ANANSE). Panels show AVP-CRH (cluster 35.0:*crhb*/*avp*+), AVP (35.1:*avp*+) and SST-MR (45:*sst1.1*+).

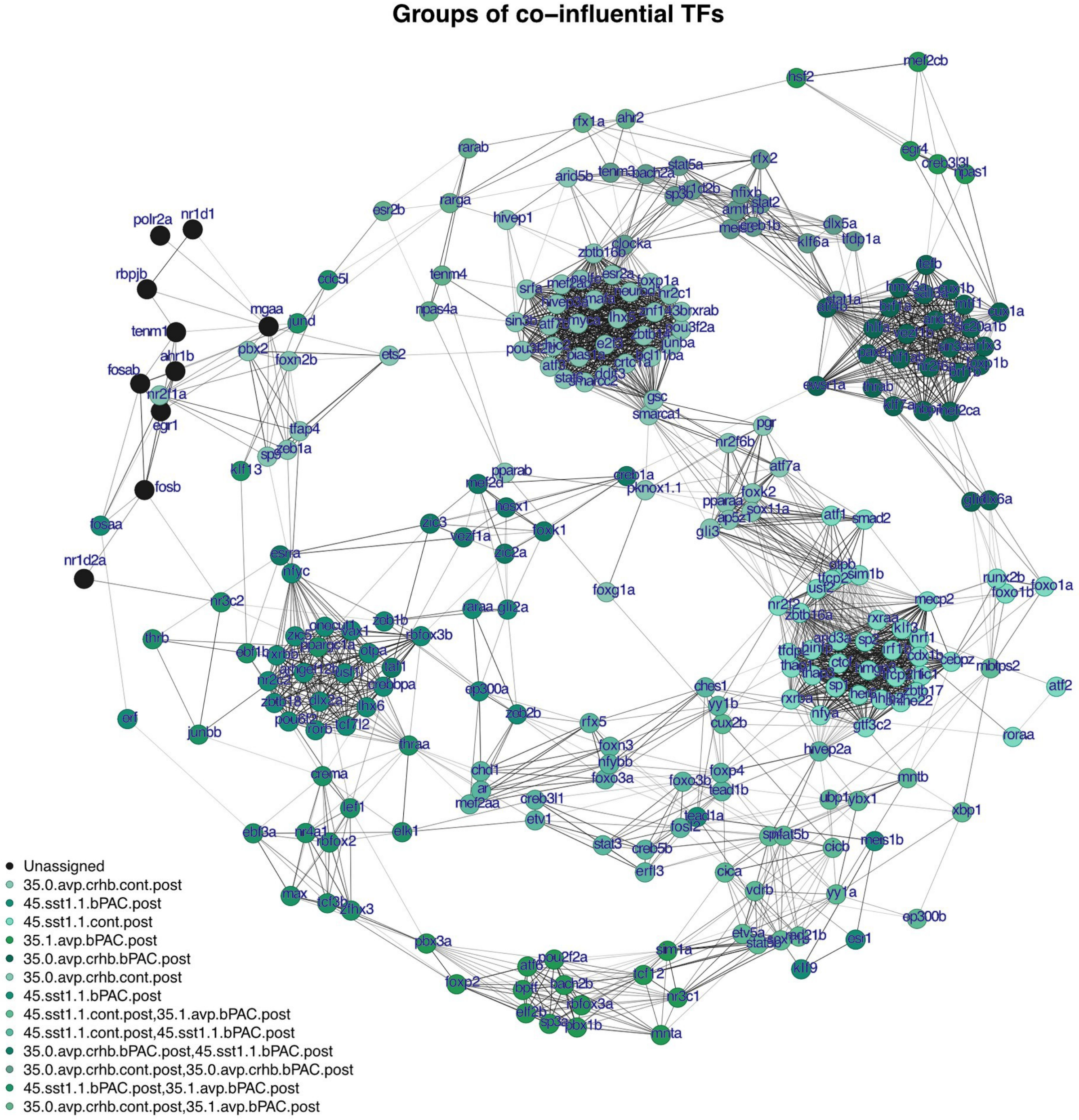


**Supplementary Fig. 13. Co-influence network of top influential transcription factors.** Network of co-influential TFs assigned to AVP-CRH (cluster 35.0:*crhb*/*avp*+), AVP (35.1:*avp*+) and SST-MR (45:*sst1.1*+) in control and bPAC+ fish after LD. Node colours indicate the cluster and condition assigned to each node (see key). A TF assigned to more than one cluster or condition appears once per assignment, so some names occur more than once; black, unassigned.

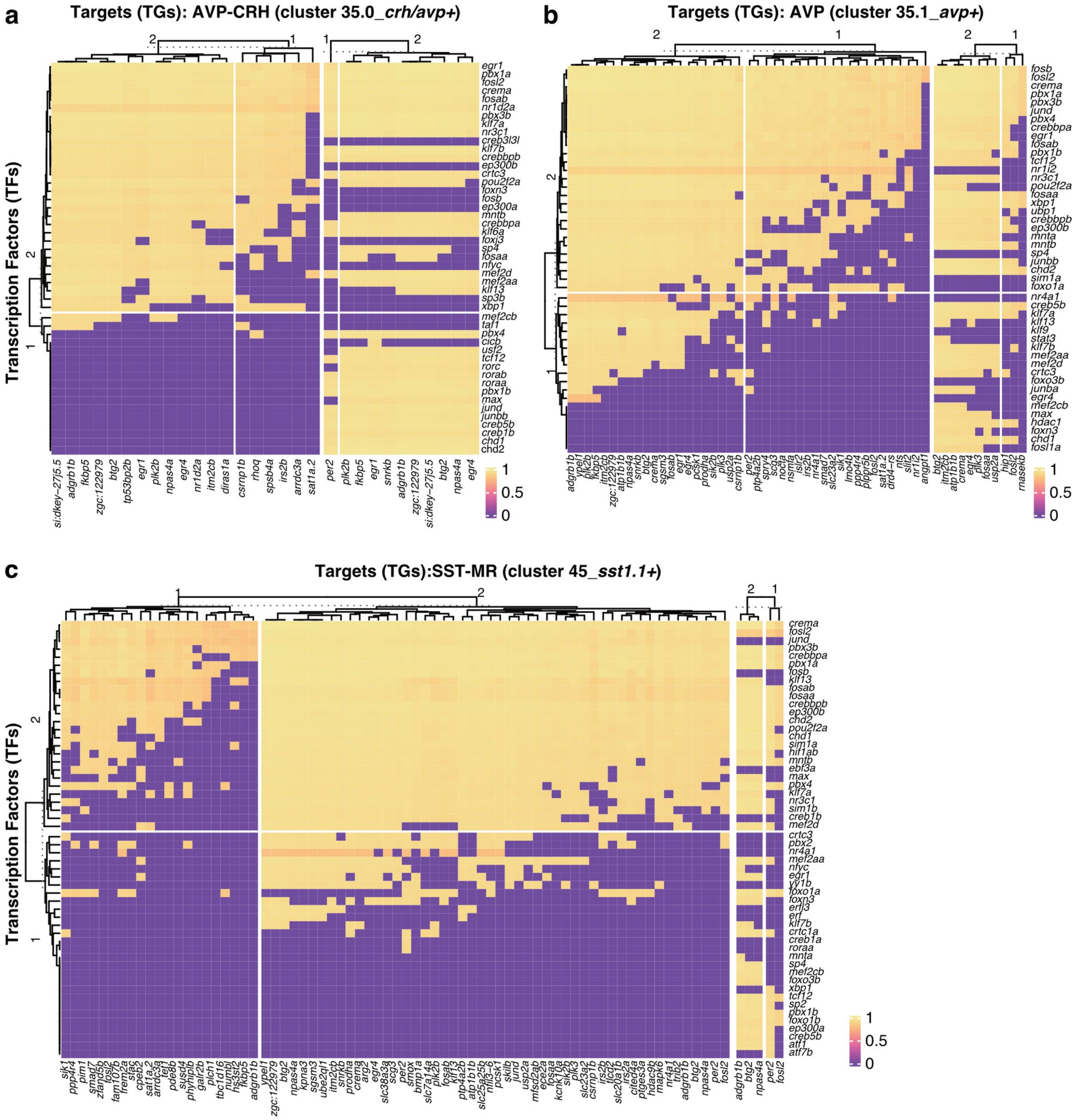


**Supplementary Fig. 14. Influential TF-to-target gene (TG) connectivity matrices.** Target genes (TG; DEGs) are shown on the x-axis and influential TFs on the y-axis. Heatmaps depict IF-target connectivity (edge probability) for DEGs in both control and dGC-OE groups for AVP-CRH (cluster 35.0:*crhb/avp*+) (a), AVP (cluster 35.1:*avp*+) (b), and SST-MR (cluster 45:sst1.1+) (c). In each heat map, the left block shows bPAC+ and the right block shows control fish.

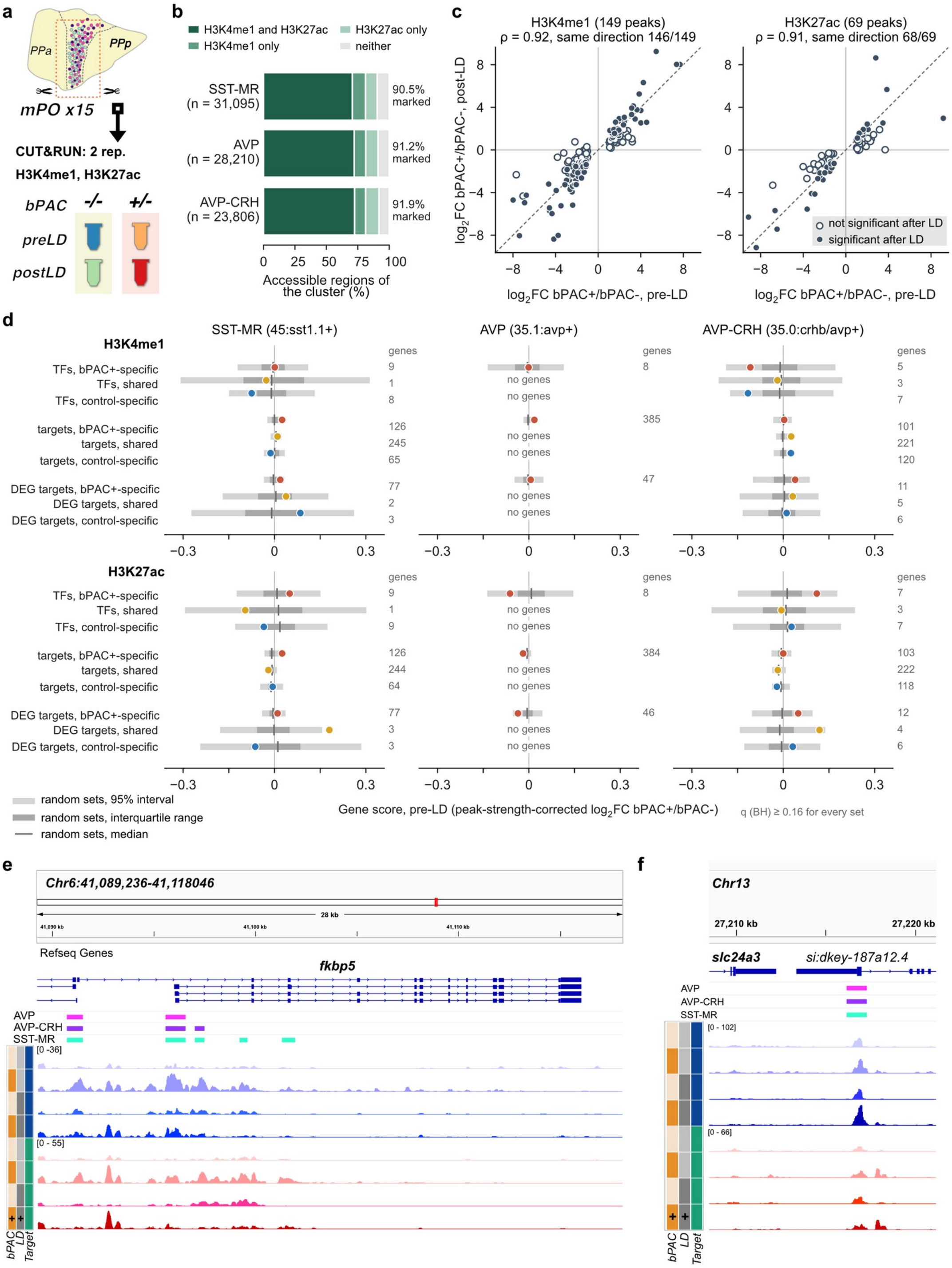


**Supplementary Fig. 15. CUT&RUN profiling of histone modifications in the mesopreoptic area.** **a** Design: H3K4me1 and H3K27ac (two replicates per group) with H3K27me3 and IgG controls in the mesopreoptic area of bPAC- and bPAC+ fish before (pre-LD) and after LD (pooled tissue from 15 fish per sample; 24 reactions). **b** Fraction of accessible regions in SST-MR, AVP and AVP-CRH (clusters 45:*sst1.1*+, 35.1:*avp*+ and 35.0:*crhb*/*avp*+) that overlap H3K4me1 or H3K27ac peaks. **c** log2FC of bPAC+ versus bPAC- fish before and after LD for the peaks that differed before LD (H3K4me1, 149 peaks; H3K27ac, 69 peaks; Spearman $\rho = 0.92$ and 0.91). **d** Pre-LD gene scores (peak-strength-corrected log2FC of cluster-accessible peaks within 20 kb) of the bPAC+-specific, shared and control-specific ANANSE sets against size-matched random gene sets. **e** H3K27ac and H3K4me1 at the *fkbp5* locus (Chr6:41,089,236-41,118,046); signal was normalised to the IgG background for visualisation only. **f** H3K27ac and H3K4me1 at an element 6.5 kb downstream of *slc24a3*. Differential peaks: DESeq2 Wald test, adjusted $p < 0.05$ and $|\text{log2FC}| \geq 1$; gene sets: 2,000 matched random sets (Supplementary Note 3, Supplementary Data 15). e,f: blue tracks (dark blue target bar), H3K27ac; red tracks (green target bar), H3K4me1. Side bars: bPAC- (beige) or bPAC+ (orange), pre-LD (light grey) or post-LD (dark grey). Bars above the tracks, snATAC-seq peaks of AVP, AVP-CRH and SST-MR.

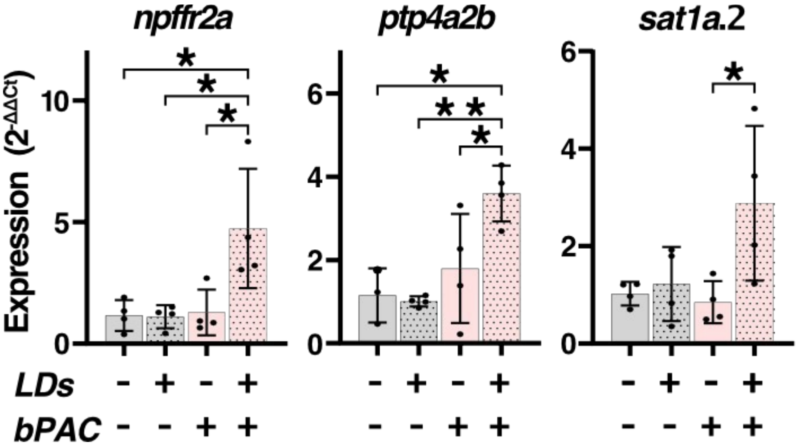


**Supplementary Fig. 16. qPCR analysis of candidate gene expression in the preoptic area.** Relative expression ($2^{-\Delta\Delta Ct}$) of *npffr2a*, *ptp4a2b* and *sat1a.2* in preoptic area tissue from bPAC- and bPAC+ fish before and after LD, normalized to bPAC- fish of the same LD condition). n = 4 pools of 12 fish per condition (3 for bPAC- without LD, *ptp4a2b*). Dots represent individual pools; bars and error bars show the mean and SD. Brackets with asterisks, significant Tukey-Kramer comparisons after a one-way ANOVA of the untransformed values (*, $p < 0.05$; **, $p < 0.01$); this is a sensitivity analysis and not the primary analysis. In the primary analysis, a two-way ANOVA (dGC-OE history x LD) per gene on log2 values with Tukey-Kramer tests, only *npffr2a* differed significantly (bPAC+ after LD versus each of the other three groups, p = 0.020 to 0.029; Supplementary Note 1.6).

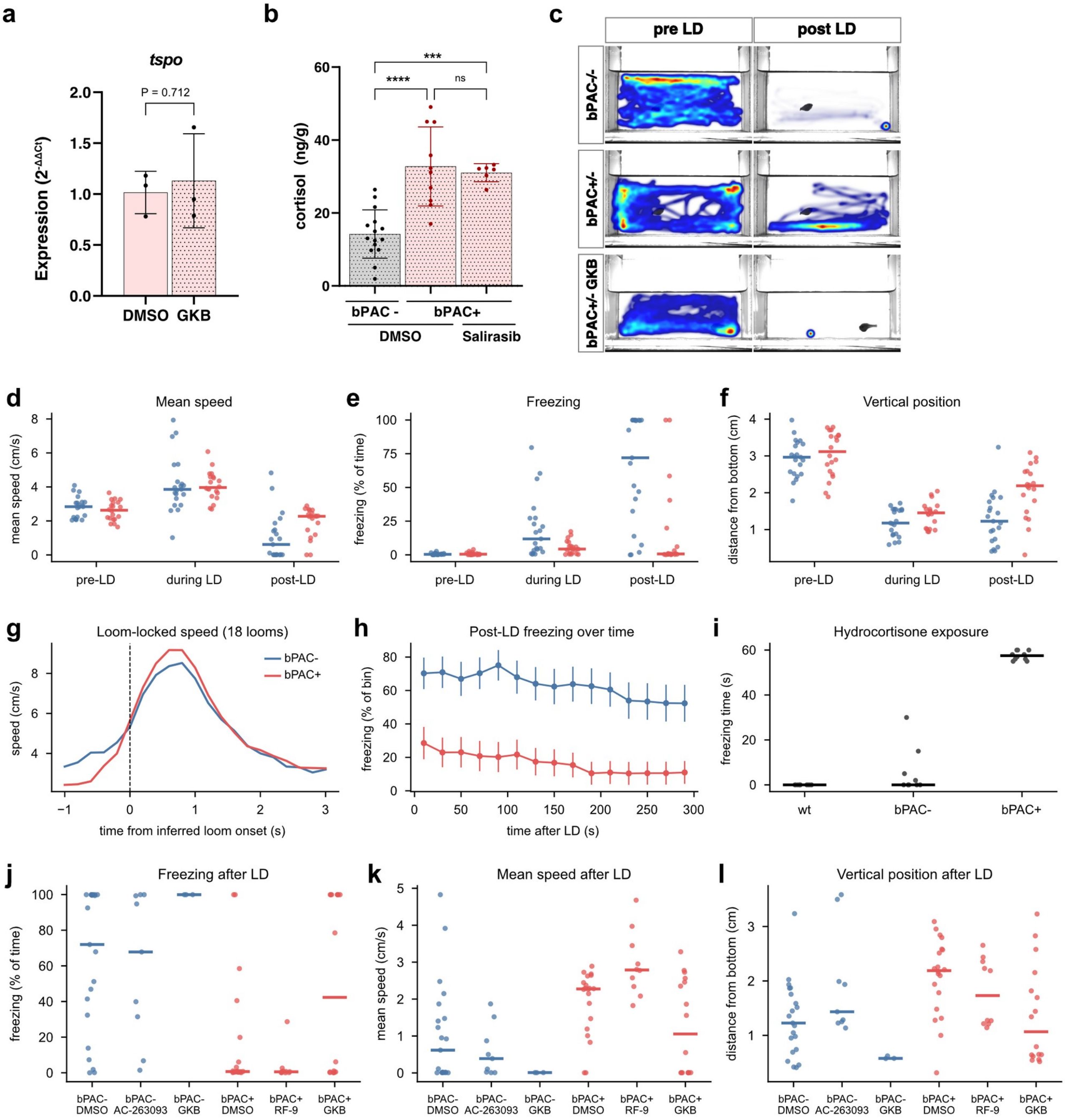


**Supplementary Fig. 17. Molecular, endocrine and behavioural effects of drug treatments.** **a** *tspo* expression in the interrenal gland after 20 min of DMSO or GKB (n = 3 pools of 10 fish per group) treatment; unpaired t test, $p = 0.712$; with three pools per group only large changes could be detected. Bars represent mean; error bars represent SD; dots represent pools. **b** Whole-body cortisol 15 min after LD in DMSO-treated bPAC- (n = 15), DMSO-treated bPAC+ (n = 10) and salirasib-treated bPAC+ (n = 6) fish (other drug groups are shown in Fig. 5c); one-way ANOVA on square-root cortisol with Tukey-Kramer tests (Supplementary Note 1.9). Salirasib did not lower cortisol in bPAC+ fish. Bars represent mean; error bars represent SD; dots represent fish; ****$p < 0.0001$, ***$p < 0.001$; ns, not significant. **c** Representative heat maps of the swimming tracks (side view) of a bPAC- fish, a bPAC+ fish and a GKB-treated bPAC+ fish before (pre-LD) and after LD; freezing is quantified in Fig. 5d (Supplementary Note 5). **d–i** Behaviour of DMSO-treated bPAC- (blue, n = 21) and bPAC+ (red, n = 20) fish: mean speed (d), freezing (e) and distance from the bottom on the 500 ml scale (f) before, during and after LD (dots, animals; lines, medians); speed aligned to the inferred loom onsets (g; 18 looming stimuli); freezing in the 5 min after LD (h; mean +/- SEM per 20 s bin); freezing time in seconds in the fifth minute (4 to 5 min) after the onset of hydrocortisone exposure of wild-type, bPAC- and bPAC+ fish (i; n = 10 per group). **j–l** Freezing (j), mean speed (k) and distance from the bottom on the 500 ml scale (l) after LD of bPAC- (blue) and bPAC+ (red) fish treated with DMSO, AC-263093, ginkgolide B (GKB) or RF-9 (dots, animals; lines, medians); Fig. 5d–f show four of these groups as bars; the values of all animals are in Supplementary Data 18. Tests are given in Supplementary Note 5.

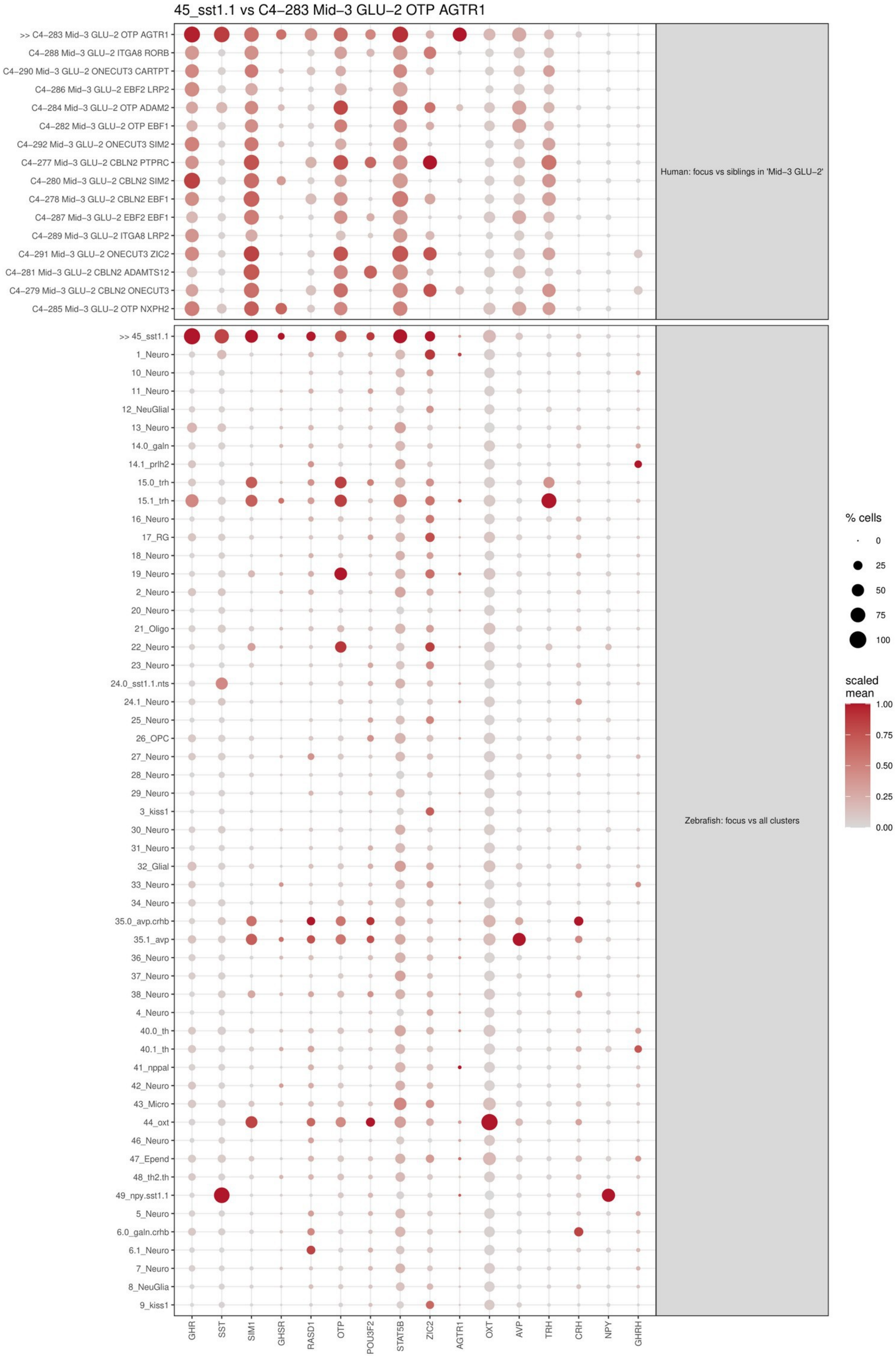


**Supplementary Fig. 18. Expression of the marker genes shared between SST-MR neurons and human hypothalamic cluster C4-283.** Dot plot of the nine genes shared between the top 100 markers of SST-MR (cluster 45:*sst1.1*+) and C4-283 (Mid-3 GLU-2 *OTPAGTR1*; *GHR*, *SST*, *SIM1*, *GHSR*, *RASD1*, *OTP*, *POU3F2*, *STAT5B* and *ZIC2*). Seven reference genes (*AGTR1*, *OXT*, *AVP*, *TRH*, *CRH*, *NPY* and *GHRH*) are shown for comparison. All genes are named by their human orthologs. Top, C4-283 and the 15 other clusters of the human Mid-3 GLU-2 family; bottom, SST-MR and the other 53 zebrafish POA clusters. Dot size represents percentage of nuclei expressing the gene; colour represent mean log-normalised expression scaled per gene across all clusters of the species (0, lowest; 1, highest).

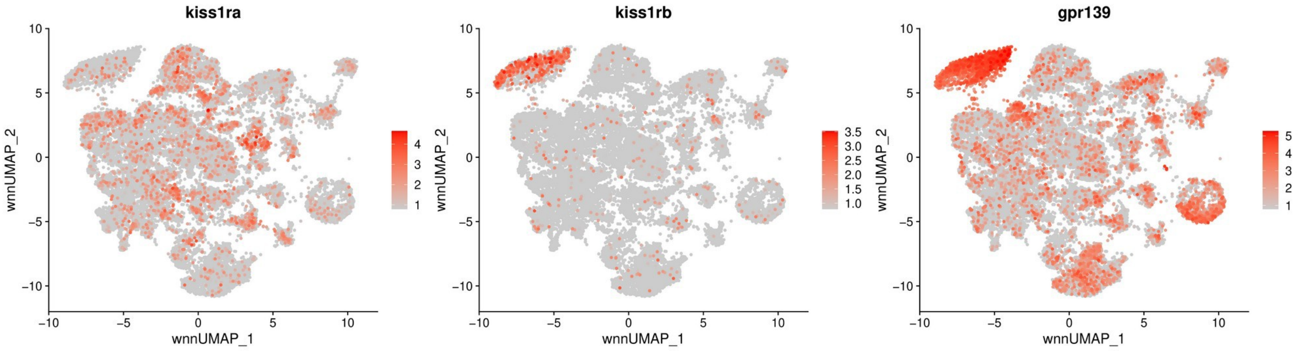


**Supplementary Fig. 19. Expression of the kisspeptin receptor genes and *gpr139*.** The two kisspeptin receptor genes differ in their expression. *kiss1ra* is expressed in AVP and AVP-CRH cells (50% and 29% of nuclei) but rarely in SST-MR (21%, not significantly more than in the other clusters, 12%), whereas *kiss1rb* is specific to the *kiss1*+ clusters KISS-3 and KISS-9 (22% and 27% of nuclei versus 3% in the other clusters). *gpr139* is enriched in the *kiss1*+ clusters (99% and 90% of nuclei) but is also detected broadly in other cells (22% and 23% of the nuclei outside KISS-3 and KISS-9, respectively; percentages from Supplementary Data 8, sheet markers).

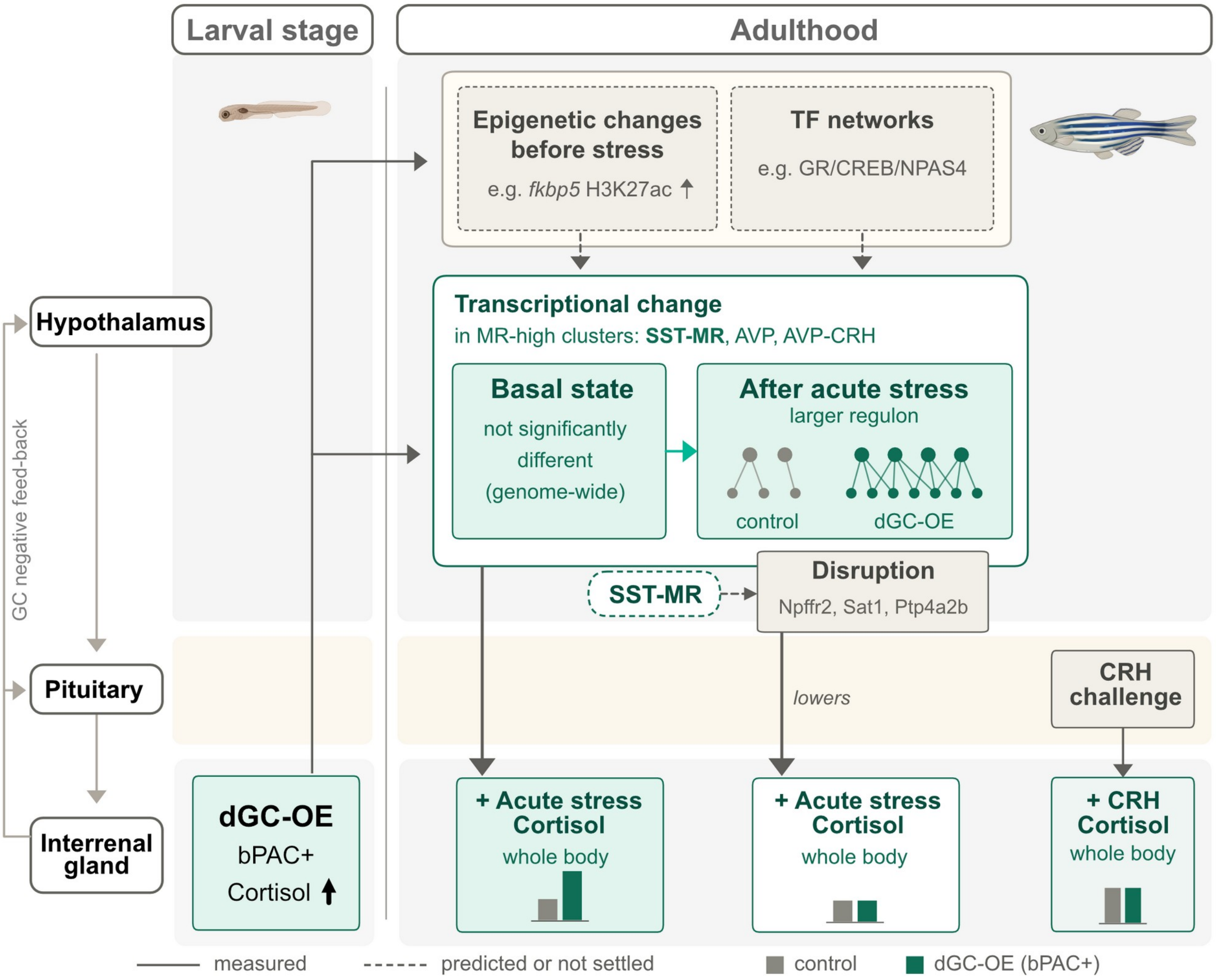



**Supplementary Fig. 20. Model: developmental glucocorticoid overexposure (dGC-OE) leaves a latent hypothalamic state that amplifies the cortisol response to acute stress.** Does early-life cortisol excess change the adult stress axis, and at which level? In bPAC+ larvae, bPAC activation in the interrenal gland raises cortisol (Supplementary Fig. 1a). In adults, the cortisol response to CRH, which tests the pituitary and the interrenal gland together, is unchanged (Supplementary Fig. 1b). By contrast, the mineralocorticoid receptor-high (MR-high) hypothalamic clusters (SST-MR, AVP and AVP-CRH) are silent before stress but respond more strongly after acute stress, with a larger regulon (Fig. 4g–i), and post-stress cortisol is higher (46.1 versus 25.3 ng/g in females; Fig. 1b). F0 disruption of *npffr2a*, *ptp4a2b* or *sat1a.2*, selected from SST-MR, lowers cortisol to levels not significantly different from bPAC- (Fig. 5b). The effect therefore appears to reside in the hypothalamic response; SST-MR remains a candidate site, because crispants are mosaic and the disruption is systemic. Rows follow the hypothalamic–pituitary–interrenal (HPI) axis (left); columns show the larval and the adult stage. Solid boxes and arrows show what was measured in this study; dashed boxes and arrows show elements that are predicted or not settled. Grey arrows show the established organisation of the HPI axis, including glucocorticoid negative feedback, which was not tested here. Bars and networks are schematic.

### Supplementary Note 1. Statistical analysis of every structured panel.

Supplementary Table 10 lists every panel with a factorial or comparative structure, the submitted test and the revised analysis. Where a data file lacks a factor named in the legend, the analysis follows the data. For each panel we report n, design, model, transformation, assumption checks, all model terms, post hoc tests with their correction and effect sizes with 95% CI. Fig. 5c is analysed in Supplementary Note 1.12 and the behaviour of Fig. 5d–f in Supplementary Note 5.

**Supplementary Table 10. Inventory of structured panels and revised analyses.** Provided in Supplementary_Tables_1-61.xlsx, sheet Table 10.

#### 1.1 whole-body cortisol in basal, mock and post-LD animals (Fig. 1b).

The combined acute stress (LD together with the handling and transfer it requires; the two are not separated, because LD cannot be delivered without handling) raised whole-body cortisol in both genotypes, about 4-fold from basal to post-LD overall and about 6-fold in females of both genotypes (5.9 in bPAC- and 6.1 in bPAC+). Cortisol was higher in bPAC+ than in bPAC- animals in every condition and in both sexes (2.3-fold overall; 1.8-fold at basal and 2.1-fold post-LD). A sex difference in this effect is neither shown nor excluded. In females the proportional rise was therefore the same in both genotypes, and bPAC+ females reached the higher absolute post-stress level (46.1 versus 25.3 ng/g, raw means) with a higher level already at basal. The absolute rise from the mock condition to post-LD was numerically larger in bPAC+ females (+23.0 versus +15.1 ng/g; interaction $p = 0.40$), which the experiment cannot resolve. In males the absolute rise was +3.9 ng/g in bPAC+ and +6.8 ng/g in bPAC- animals (difference -2.9 ng/g, 95% CI -22.0 to 16.3; interaction $p = 0.74$), because handling alone had already raised cortisol of bPAC+ males to 31.6 ng/g (raw mean), close to the post-LD level of bPAC- females (25.3 ng/g). Glucocorticoid receptor occupancy and transcriptional activation depend on the concentration of cortisol (Stavreva et al., 2009), and whole-body cortisol is a proxy for the circulating concentration, so absolute levels and rises are given next to the ratios. An independent data set of females from our previous study (Choi et al., 2024; not pooled with Fig. 1b) agrees: before handling, cortisol was 2.2-fold higher in bPAC+ than in bPAC- animals (95% CI 1.0 to 4.5. Tukey $p = 0.037$), and it rose 10- to 16-fold from before handling to 15 min after LD in every genotype. Post hoc, sex-specific and interaction contrasts are exploratory.

In total, 113 independent animals (7 to 12 per group; Supplementary Table 12) were tested in a 2 x 2 x 3 design of sex, genotype (bPAC-, bPAC+) and condition: basal (before handling), mock (handled and transferred to the LD arena without LD) and post-LD (15 min after LD). One basal bPAC- female with a very low but confirmed value (0.00046 ng/g) is retained. Unit: ng/g. Cortisol was square-root transformed (Box-Cox lambda 0.31; the same transformation as for Fig. 5c), and the residuals met the assumptions (Shapiro-Wilk $p = 0.61$; Levene $p = 0.086$). The primary analysis was a Type III three-way ANOVA with sum-to-zero contrasts on the transformed values (Supplementary Table 11). Effects are given as ratios of back-transformed means with delta-method 95% CI, and pairwise comparisons are Tukey-Kramer adjusted. Analyses on the raw scale (HC3-robust) and on the log scale are sensitivity analyses (Supplementary Table 18).

**Type III three-way ANOVA (sum-to-zero contrasts) (Supplementary Table 11).** Condition: $F(2, 101) = 47.2$, $p < 0.0001$; mock raised cortisol 2.33-fold over basal (95% CI 1.64 to 3.32) and LD a further 1.75-fold (1.36 to 2.26). Genotype: $F(1, 101) = 50.4$, $p < 0.0001$; bPAC+ 2.30-fold higher than bPAC- (1.80 to 2.93), in every condition (basal 1.79, Holm $p = 0.050$; mock 3.16 and post-LD 2.06, both $p < 0.0001$; Supplementary Table 15). Sex x genotype: $F(1, 101) = 3.04$, $p = 0.084$; ratio 2.88 in males (1.97 to 4.22) and 1.85 in females (1.36 to 2.52). Sex x condition: $F(2, 101) = 4.2$, $p = 0.018$ (the rise from mock to post-LD was larger in females than in males, $p = 0.035$, whereas the rise from basal to mock did not differ between the sexes, $p = 0.59$; contrasts on the square-root scale, averaged over genotype). Genotype x condition: $F(2, 101) = 3.94$, $p = 0.022$ (raw scale $p = 0.0024$; log scale without the low animal $p = 0.181$), a larger absolute genotype difference after handling and LD. The proportional rise after LD did not differ clearly between genotypes (ratio of fold changes 0.65, 95% CI 0.38 to 1.13; Holm $p = 0.76$). Sex ($p = 0.641$) and the three-way interaction ($p = 0.700$) were not significant. With 113 animals only interactions with a partial eta squared of about 0.07 or more are detected with 80% power.

**Post hoc comparisons (Tukey-Kramer over all 66 pairs of the 12 groups; Supplementary Tables 13 and 14).** Handling raised cortisol in bPAC+ females (3.12-fold, $p = 0.013$) and males (2.76, $p = 0.016$) but not significantly in bPAC- animals.

LD raised cortisol significantly in bPAC- and bPAC+ females ($p = 0.014$ and 0.025) but not in males. bPAC+ exceeded bPAC- in males after mock handling and LD ($p = 0.0006$ and 0.022) but in no condition in females after correction (p 0.11 to 0.99). Post-LD exceeded basal in bPAC- females (5.9-fold, $p < 0.0001$), bPAC+ females (6.1-fold, $p < 0.0001$) and bPAC+ males (3.1-fold, $p = 0.002$). Of the 66 pairs, 30 had an adjusted $p < 0.05$: 9 of the 24 pairs that differ in one factor, 15 of the 30 that differ in two factors and 6 of the 12 that differ in all three. Supplementary Table 13 gives the 20 pairs that differ in one factor and do not compare basal with post-LD; Supplementary Table 14 gives all 66 pairs.

**Within each sex (Supplementary Table 16).** Females: genotype $p = 0.0005$, condition $p < 0.0001$, genotype x condition $p = 0.395$. Males: genotype and condition $p < 0.0001$, genotype x condition $p = 0.023$.

**Sensitivity (Supplementary Tables 17, 18).** In 2,000 balanced subsamples of 7 animals per group, genotype and condition were significant in 100%, sex x genotype in 18%, sex x condition in 54% and genotype x condition in 50%. On the log scale without the low basal animal, genotype, condition and sex x condition were significant, and sex x genotype ($p = 0.053$) and genotype x condition ($p = 0.181$) were not.

**Supplementary Table 11. Type III three-way ANOVA of whole-body cortisol for Fig. 1b**. Provided in Supplementary_Tables_1-61.xlsx, sheet Table 11.

**Supplementary Table 12. Cortisol by group for Fig. 1b.** Provided in Supplementary_Tables_1-61.xlsx, sheet Table 12.

**Supplementary Table 13. Tukey-Kramer contrasts for Fig. 1b (the 20 pairs that differ in one factor and do not compare basal with post-LD; all 66 pairs in Supplementary Table 14).** Provided in Supplementary_Tables_1-61.xlsx, sheet Table 13.

**Supplementary Table 14. All 66 Tukey-Kramer pairs of the 12 groups of Fig. 1b, sorted by the number of factors in which the two groups differ.** Provided in Supplementary_Tables_1-61.xlsx, sheet Table 14.

**Supplementary Table 15. Planned contrasts for Fig. 1b**. Provided in Supplementary_Tables_1-61.xlsx, sheet Table 15.

**Supplementary Table 16. Type III two-way ANOVA (genotype x condition) within each sex for Fig. 1b (square-root scale).** Provided in Supplementary_Tables_1-61.xlsx, sheet Table 16.

**Supplementary Table 17. Stability of the square-root-scale ANOVA in 2000 random balanced subsamples.** Provided in Supplementary_Tables_1-61.xlsx, sheet Table 17.

**Supplementary Table 18. Sensitivity analyses for Fig. 1b**. Provided in Supplementary_Tables_1-61.xlsx, sheet Table 18.

#### 1.2 Fig. 1c: cortisol time course in females.

In total, 80 independent females (ctrl, bPAC-, bPAC+) sampled once at 0, 5, 15, 30 or 45 min ($n = 6$ per genotype and time; 2 to 4 at 0 min; Supplementary Table 19). ctrl are wild-type fish. Fig. 1c plots the raw values as medians (lines), interquartile ranges (boxes) and ranges (whiskers), whereas the tests below use the log scale and compare geometric means (Supplementary Table 19 gives mean, SD, median and geometric mean).

**Type III two-way ANOVA (genotype x time) on log cortisol (Supplementary Table 20).** Box-Cox lambda 0.14, 95% interval -0.02 to 0.32. Levene $p = 0.38$, Shapiro-Wilk $p = 0.051$). bPAC- and bPAC+ were compared with ctrl by Dunnett tests at each time point (ratios of geometric means with simultaneous 95% CI); Holm adjustment over all ten comparisons is a sensitivity analysis.

Time: $F(4, 65) = 53.7$, $p < 0.0001$; genotype: $F(2, 65) = 7.49$, $p = 0.0012$ (Supplementary Table 20). Genotype x time: $p = 0.0091$, but not without the 0 min cells ($p = 0.92$) or with HC3-robust errors ($p = 0.75$; Supplementary Table 22). bPAC+ had 1.6, 1.8 and 1.8 times the cortisol of ctrl at 5, 15 and 30 min (Dunnett $p = 0.047$, 0.019 and 0.032) but not at 0 or 45 min; bPAC- did not differ from ctrl (all $p > 0.2$). After Holm adjustment over the ten comparisons none was significant (p 0.19 to 0.37). Raw and square-root scales gave the same time points. A nominal difference of bPAC- at 0 min with the pooled error rests on two animals per group and is not interpreted.

**Supplementary Table 19. Cortisol by genotype and time for Fig. 1c.** Provided in Supplementary_Tables_1-61.xlsx, sheet Table 19.

**Supplementary Table 20. Type III two-way ANOVA of log cortisol for Fig. 1c**. Provided in Supplementary_Tables_1-61.xlsx, sheet Table 20.

Supplementary Table 21**. Dunnett many-to-one comparisons against ctrl at each time point for Fig. 1c**. Provided in Supplementary_Tables_1-61.xlsx, sheet Table 21.

**Supplementary Table 22. Sensitivity analyses for Fig. 1c**. Provided in Supplementary_Tables_1-61.xlsx, sheet Table 22.

##### 1.3 Supplementary Fig. 1b: cortisol after CRH.

This experiment is separate from Fig. 1b and was not pooled with it.

In total, 60 independent animals, 10 per group, in a 3 x 2 design of genotype (wt, bPAC-, bPAC+) and CRH (none, 20 min after CRH; Supplementary Table 23), analysed as a factorial.

**Type III two-way ANOVA (genotype x CRH) on cortisol, as in Supplementary Fig. 1b, with Tukey's multiple comparisons of the six groups. Variances differed between groups on this scale (Levene $p = 0.0071$; Shapiro-Wilk $p = 0.019$), so the analysis was repeated on log cortisol** (Box-Cox lambda 0.15; Levene $p = 0.60$, Shapiro-Wilk $p = 0.050$; Tukey-Kramer comparisons with the pooled error). To judge whether bPAC+ and control animals respond alike, genotype contrasts on the log scale are also given with 90% CI and two one-sided tests (TOST) against margins of 1.5 and 2 times, chosen post hoc (Supplementary Table 25).

Genotype: $F(2, 54) = 2.39$, $p = 0.101$; CRH: $F(1, 54) = 37.80$, $p < 0.0001$; genotype x CRH: $F(2, 54) = 1.33$, $p = 0.273$ (Supplementary Table 24). CRH raised cortisol in wildtype (mean 6.8 to 26.0 ng/g; Tukey $P = 0.0008$) and bPAC+ fish (8.8 to 26.6 ng/g; $P = 0.0022$) but not significantly in bPAC- fish (6.4 to 16.2 ng/g; $P = 0.24$). After CRH no two genotypes differed (wildtype and bPAC+, $P > 0.99$; wildtype and bPAC-, $P = 0.24$; bPAC- and bPAC+, $P = 0.18$). On log cortisol, CRH raised cortisol ($F(1, 54) = 42.3$, $p < 0.0001$) 3.6-fold in wildtype, 2.8-fold in bPAC- and 3.5-fold in bPAC+ animals, significantly in all three (Holm p of 0.0022 or less); genotype ($p = 0.322$) and genotype x CRH ($p = 0.800$) were not significant. After CRH, bPAC+ had 1.03 times the cortisol of wildtype (95% CI 0.55 to 1.95) and 1.55 times that of bPAC- (0.82 to 2.93). Equivalence to wildtype was shown within 2 times (TOST $p = 0.021$) but not within 1.5 times ($p = 0.12$), nor against bPAC-. With 10 animals per group only ratios of about 2.4 or more were detectable with 80% power.

**Supplementary Table 23. Cortisol by group for Supplementary Fig. 1b.** Provided in Supplementary_Tables_1-61.xlsx, sheet Table 23.

**Supplementary Table 24. Type III two-way ANOVA of cortisol for Supplementary Fig. 1b.** Provided in Supplementary_Tables_1-61.xlsx, sheet Table 24.

**Supplementary Table 25. Contrasts for Supplementary Fig. 1b on the log scale**. Provided in Supplementary_Tables_1-61.xlsx, sheet Table 25.

#### 1.4 Fig. 2h and 2j.

*fosab* CTCF and *nr3c2* by region. Fig. 2h: *fosab* CTCF in *sst1.1*+ cells in PPa, mPO and vTH of 3 wildtype and 3 bPAC+ fish after LD, one value per fish and region (Supplementary Table 26). Fig. 2j: *nr3c2* CTCF in *sst1.1*+ cells in PPa, mPO1 (ventral mPO), mPO2 (middle mPO) and vTH, three fish per region, one value per fish (Supplementary Table 29).

**Two-way ANOVA with genotype between fish and region within fish.** Greenhouse-Geisser correction, repeated on the log scale. Genotypes were compared within regions by Welch t tests (Holm) and regions within genotypes by paired t tests (Sidak).

Region: $F(2, 8) = 75.8$, Greenhouse-Geisser $p < 0.0001$; *fosab* CTCF was highest in the mPO in both genotypes (Sidak $p = 0.042$ and 0.043 against PPa). Genotype: $p = 0.45$. Region x genotype: $p = 0.0031$ on the raw scale but 0.21 on the log scale. bPAC+ and wildtype fish did not differ in any region (mPO Holm $p = 0.42$).

Fig. 2j. Ordinary one-way ANOVA across the four regions, three fish per region, one value per fish (GraphPad Prism): $F(3, 8) = 23.91$, $p = 0.0002$, R squared 0.90. The standard deviations did not differ (Brown-Forsythe $F(3, 8) = 0.66$, $p = 0.60$). Tukey's multiple comparisons test: *nr3c2* was highest in the mPO1 (mean 101.2, against 18.4 in PPa, 43.4 in mPO2 and 6.4 in vTH; adjusted $p = 0.0006$, 0.0063 and 0.0002). No other pair differed (PPa against mPO2 $p = 0.25$, PPa against vTH $p = 0.76$, mPO2 against vTH $p = 0.064$). The error bars of the panel are SD.

**Supplementary Table 26. *fosab* CTCF in *sst1.1*+ cells by region and genotype for Fig. 2h.** Provided in Supplementary_Tables_1-61.xlsx, sheet Table 26.

**Supplementary Table 27. Two-way ANOVA with repeated measures on region (genotype between fish; 3 wildtype and 3 bPAC+ fish) for Fig. 2h.** Provided in Supplementary_Tables_1-61.xlsx, sheet Table 27.

**Supplementary Table 28. Pairwise comparisons for Fig. 2h**. Provided in Supplementary_Tables_1-61.xlsx, sheet Table 28.

**Supplementary Table 29. *nr3c2* CTCF in *sst1.1*+ cells by region for Fig. 2j. n = 3 fish per region; one-way ANOVA $F(3, 8) = 23.91$, $p = 0.0002$; mean difference from mPO1 with 95% CI and Tukey adjusted p.** Provided in Supplementary_Tables_1-61.xlsx, sheet Table 29.

#### 1.5 Fig. 3g: *npffr2a* in *sst1.1*+ cells.

Fraction of *sst1.1*+ cells expressing *npffr2a* after LD, one value per fish (bPAC- $n = 5$, bPAC+ $n = 6$; Supplementary Table 30); a two-group comparison. Welch's t test, checked by an exact permutation test, the Hodges-Lehmann shift and Welch's test on the arcsine square-root scale, because the fractions are bounded and the variances differ. The fraction was higher in bPAC+ fish (mean 0.214 versus 0.023; difference 0.191, 95% CI 0.077 to 0.305; Welch $p = 0.0070$; Hedges' $g = 2.11$). All bPAC+ values exceeded all bPAC- values (exact permutation $p = 0.0043$; arcsine scale $p = 0.0007$).

**Supplementary Table 30. Fraction of *sst1.1*+ cells expressing *npffr2a* per fish for Fig. 3g (bPAC+ versus bPAC-).** Provided in Supplementary_Tables_1-61.xlsx, sheet Table 30.

#### 1.6 Supplementary Fig. 16: qPCR of *npffr2a*, *ptp4a2b* and *sat1a.2* in the POA.

POA pools of 12 fish ($n = 4$ per group; 3 for control without LD, *ptp4a2b*) in a 2 x 2 design of dGC-OE history and LD (Supplementary Table 31). Values are $2^{-\Delta\Delta Ct}$ relative to the negative control of the same LD condition, so the LD effect in controls is fixed at 1. The informative terms are the genotype effect within each condition and the genotype x LD interaction.

**Type III two-way ANOVA per gene on log2 relative expression**. raw-scale variances were unequal. On the log2 scale the assumptions were met except for *ptp4a2b* (Shapiro-Wilk $p = 0.030$ and Bartlett $p = 0.0049$, but Levene $p = 0.23$). Tukey-Kramer comparisons; the raw-scale and one-way analyses are sensitivity analyses (Supplementary Tables 31, 32).

*npffr2a*: interaction $F(1, 12) = 5.40$, $p = 0.038$; bPAC+ after LD 4.34 times controls after LD (95% CI 1.25 to 15.13; Tukey $p = 0.020$) and 1.09 times without LD. The same on the raw scale. *ptp4a2b*: interaction $p = 0.177$ on the log2 scale (raw scale $p = 0.044$); bPAC+ after LD 3.54 times controls ($p = 0.107$). *sat1a.2:* interaction $p = 0.060$; bPAC+ after LD 2.53 times controls ($p = 0.152$). For all three genes bPAC+ without LD did not differ from controls (0.77 to 1.23 times).

**Supplementary Table 31. Type III two-way ANOVA (dGC-OE x LD) of relative expression for Supplementary Fig. 16 per gene**. Provided in Supplementary_Tables_1-61.xlsx, sheet Table 31.

**Supplementary Table 32. Tukey-Kramer comparisons for Supplementary Fig. 16** Provided in Supplementary_Tables_1-61.xlsx, sheet Table 32.

#### 1.7 Fig. 5g: freezing after hydrocortisone.

Freezing time in the fifth minute (4 to 5 min) after the onset of hydrocortisone exposure (s; maximum 60) of 10 animals per genotype (wt, bPAC-, bPAC+), one value per animal (Supplementary Table 33); a one-way comparison. One-way ANOVA with Tukey tests; because freezing is bounded (all wildtype 0 s, all bPAC+ 55 to 60 s), it was confirmed by Kruskal-Wallis and exact permutation rank-sum tests (Holm). The same data appear in Note 5 (Supplementary Table 61). Genotype: $F(2, 27) = 296.8$, $p < 0.0001$; Kruskal-Wallis $p < 0.0001$. bPAC+ froze 52.3 s longer than bPAC- (95% CI 45.8 to 58.8) and 57.5 s longer than wildtype (both Holm $p < 0.0001$); bPAC- and wildtype did not differ significantly (Tukey $p = 0.134$).

**Supplementary Table 33. Freezing time in the fifth minute after the onset of hydrocortisone exposure for Fig. 5g.** Provided in Supplementary_Tables_1-61.xlsx, sheet Table 33.

#### 1.8 Fig. 5i: *fosab* CTCF after drug treatment.

Post-LD bPAC+ fish treated with DMSO ($n = 7$), RF-9 ($n = 7$) or GKB ($n = 9$), one value per fish (Supplementary Table 34); a one-way comparison. The one-way ANOVA met its assumptions; it was repeated on the log scale and as Welch's ANOVA, with Dunnett tests against DMSO and Tukey-Kramer tests. Treatment: $F(2, 20) = 37.09$, $p < 0.0001$. CTCF was lower after RF-9 (0.60 times DMSO, 95% CI 0.44 to 0.83; Dunnett $p = 0.0002$) and after GKB (0.35 times, 0.26 to 0.47; $p < 0.0001$), and lower after GKB than after RF-9 (Tukey $p = 0.0065$).

**Supplementary Table 34. *fosab* CTCF by treatment for Fig. 5i**. Provided in Supplementary_Tables_1-61.xlsx, sheet Table 34.

**Supplementary Table 35. Analyses for Fig. 5i.** Provided in Supplementary_Tables_1-61.xlsx, sheet Table 35.

#### 1.9 Supplementary Figs. 17a and 17b.

**Supplementary Fig. 17a**: *tspo* expression in the interrenal gland after GKB or DMSO ($n = 3$ pools of 10 fish per group; Supplementary Table 36). Unpaired t-test: difference 0.12 (95% CI -0.70 to 0.93), $p = 0.712$. With three pools only a change of about 80% of the DMSO mean was detectable.

Supplementary Fig. 17b shows post-LD cortisol of DMSO-treated bPAC- ($n = 15$), DMSO-treated bPAC+ ($n = 10$) and salirasib-treated bPAC+ fish ($n = 6$); the other groups are in Fig. 5c (Supplementary Table 37). One-way ANOVA on square-root cortisol (scale chosen by Box-Cox; assumptions met) with Tukey-Kramer comparisons; Welch, Kruskal-

Wallis and raw-scale tests are sensitivity analyses. $F(2, 28) = 19.3$, $p < 0.0001$. DMSO-treated bPAC+ fish had 2.39 times the cortisol of DMSO-treated bPAC- fish (Tukey $p < 0.0001$). Salirasib-treated bPAC+ fish had 0.97 times that of DMSO-treated bPAC+ fish (95% CI 0.65 to 1.45; $p = 0.98$) and 2.32 times that of DMSO-treated bPAC- fish ($p = 0.0003$).

**Supplementary Table 36. *tspo* expression in the interrenal gland after DMSO or GKB for Supplementary Fig. 17a**. Provided in Supplementary_Tables_1-61.xlsx, sheet Table 36.

**Supplementary Table 37. Post-LD whole-body cortisol for Supplementary Fig. 17b and Tukey-Kramer comparisons.** Provided in Supplementary_Tables_1-61.xlsx, sheet Table 37.

#### 1.10. LD effect on cortisol (Fig. 1b, Fig. 1c, Fig. 5c).

The additional handling probably raised the pre-LD cortisol of bPAC- animals (mean 17.5 in Fig. 5c against 10.2 in the mock condition of Fig. 1b; bPAC+ 19.2 against 23.1), which may explain why vehicle-treated bPAC- animals showed no LD-evoked rise in Fig. 5c; the experiments differ in several respects, and this was not tested. In Fig. 5c fish rested in the arena for 40 min and were treated for 20 min before LD, whereas in Figs 1b and 1c they were left for 2 to 5 min.

#### 1.11 Fig. 5b: whole-body cortisol of F0 crispants after LD.

Design. Whole-body cortisol 15 min after LD in female fish of eight groups in a 2 x 4 design: genotype (bPAC-, *Tg(star:bPAC-2A-tdTomato)*$^{uex300-/-}$; bPAC+, *Tg(star:bPAC-2A-tdTomato)*$^{uex300+/-}$) and gene disruption (mock injection or F0 disruption of *npffr2a*, *ptp4a2b* or *sat1a.2*; only fish identified as edited, Supplementary Table 4). The bPAC- groups had $n = 10$ (mock), 21 (*npffr2a*), 12 (*ptp4a2b*) and 19 (*sat1a.2*) and the bPAC+ groups $n = 28$, 11, 13 and 10 (124 animals; Supplementary Table 38, Fig. 5b).

Analysis. The design is a 2 x 4 factorial, so the analysis is a two-way ANOVA of genotype and gene disruption with their interaction (Type III sums of squares), followed by Tukey-Kramer comparisons of the eight groups (28 comparisons). On the raw scale the variances differ between groups (Levene $p = 0.0006$) and the residuals are not normal (Shapiro-Wilk $p = 0.0002$). The analysis is therefore on square-root cortisol (residuals normal, Shapiro-Wilk $p = 0.24$; variances not significantly different, Levene $p = 0.052$; on the natural-log scale Levene $p = 0.10$ and Shapiro-Wilk $p = 0.25$, and the Box-Cox exponent of the eight-group model is 0.16, 95% CI -0.08 to 0.39; Supplementary Table 39). Genotype x disruption interaction $F(3, 116) = 8.3$, $p < 0.0001$, partial eta squared 0.18 (95% CI 0.05 to 0.28). Disruption $F(3, 116) = 11.4$, $p < 0.0001$. Genotype $F(1, 116) = 3.9$, $p = 0.052$. On the natural-log scale the interaction is $F(3, 116) = 6.4$, $p = 0.0005$.

Result. The effect of the disruption in bPAC+ fish relative to that in bPAC- fish was 0.37 (95% CI 0.22 to 0.61; Holm $p < 0.0001$), 0.44 (95% CI 0.26 to 0.75; Holm $p = 0.00056$) and 0.49 (95% CI 0.30 to 0.82; Holm $p = 0.00091$) for *npffr2a*, *ptp4a2b* and *sat1a.2*. The cortisol of the bPAC+ knock-out groups did not differ significantly from that of bPAC- fish with the same disruption (ratios 0.80, 0.95 and 1.06; Tukey $p = 0.93$, $> 0.99$ and $> 0.99$), and the knock-out groups of one genotype did not differ from each other (Tukey $p = 0.96$ to 1.00). The other ratios and the Tukey p values of all 28 comparisons are in Supplementary Table 38.

Equivalence tests and pooled comparisons. Log-scale equivalence tests (TOST) of the bPAC- knock-out groups against mock-injected bPAC- fish gave $p = 0.0001$, 0.021 and 0.0008 for a margin of 2-fold and $p = 0.012$, 0.28 and 0.052 for a margin of 1.5-fold (*npffr2a*, *ptp4a2b* and *sat1a.2*; the standard deviation of the *ptp4a2b* group is 10.4 ng/g because of one value of 40.7 ng/g). The three bPAC+ knock-out groups together ($n = 34$; mean 12.3 ng/g) did not differ significantly from mock-injected bPAC- fish (mean 14.5 ng/g; Welch $p = 0.33$), nor did the three bPAC- knock-out groups together ($n = 52$; mean 13.6 ng/g; Welch $p = 0.66$).

Sensitivity analyses (Supplementary Table 39). The comparisons of mock-injected bPAC+ fish with each of the other seven groups (mock-injected bPAC- fish, the three bPAC- knock-out groups and the three bPAC+ knock-out groups) are significant in every analysis (Tukey-Kramer: $p < 0.0001$ on the raw and square-root scales and $p < 0.001$ on the natural-log scale; Games-Howell: $p < 0.002$; rank-sum tests with Holm adjustment over the 28 comparisons: $p = 0.00004$ to 0.009). No other comparison of the eight groups is significant in any analysis (smallest p over the other 21 comparisons: raw-scale Tukey 0.94, square-root Tukey 0.86, log-scale Tukey 0.66, Games-Howell 0.48, rank sum with Holm adjustment 1.00). The asterisks of the panel (raw scale) agree with the square-root analysis. On the natural-log scale two of the seven comparisons shown are $p < 0.001$ rather than $p < 0.0001$ (mock-injected bPAC+ fish versus mock-injected bPAC- fish, $p = 0.00057$, and versus *sat1a.2*-disrupted bPAC+ fish, $p = 0.00011$).

**Supplementary Table 38. Post-LD whole-body cortisol of the F0 crispants (Fig. 5b) and Tukey-Kramer comparisons.** Provided in Supplementary_Tables_1-61.xlsx, sheet Table 38.

**Supplementary Table 39. Adjusted p values of the comparisons of Supplementary Table 38 on the square-root scale (primary analysis) and in the sensitivity analyses.** Provided in Supplementary_Tables_1-61.xlsx, sheet Table 39.

##### 1.12 Fig. 5c: whole-body cortisol after drug treatment and LD.

Restricted to vehicle-treated animals the genotype by stress interaction is significant, $F(1, 36) = 9.68$, $p = 0.0036$. Decomposed with the pooled error from the full model (Supplementary Table 42). The looming challenge raises cortisol only in bPAC+ animals (Supplementary Tables 41 and 42).

Complete crossing, exact balance, no missing values. Two batches, fully crossed with all three factors. Because the design is complete and balanced, the block is orthogonal to every treatment contrast, so including it changes no point estimate and can only reduce the residual. The values below are computed without the block term and are therefore conservative.

**Supplementary Table 40. Design of Fig. 5c.** animals per group (genotype x LD x treatment; 10 per group, 160 in total). Provided in Supplementary_Tables_1-61.xlsx, sheet Table 40.

**Supplementary Table 41. Type III three-way ANOVA of whole-body cortisol for Fig. 5c.** genotype x LD x treatment; square-root scale; $N = 160$, residual df = 144. Provided in Supplementary_Tables_1-61.xlsx, sheet Table 41.

**Supplementary Table 42. Simple effects within vehicle-treated (DMSO) animals.** Provided in Supplementary_Tables_1-61.xlsx, sheet Table 42.

**Supplementary Table 43. Dunnett comparisons of each compound against vehicle within genotype and LD stratum.** Provided in Supplementary_Tables_1-61.xlsx, sheet Table 43.

**Supplementary Table 44. Treatment x LD interaction within genotype: LD-dependent rescue or general suppression.** Provided in Supplementary_Tables_1-61.xlsx, sheet Table 44.

### Supplementary Note 2. Robustness of WGCNA modules, network metrics and the differential-expression threshold

**2.1 Design of the WGCNA.** WGCNA was run separately on each of the four pooled libraries (12 animals each). The samples of a network are the 54 clusters of the library, each a pseudobulk profile summing all its nuclei (4,829 to 8,103 nuclei per library), so there are no replicates within a network. Genes with 10 or fewer, or fewer than 30, counts in total were removed, counts were normalised with DESeq2 size factors, and genes with a coefficient of variation of at least 1 (5,070 to 5,554) were z-scored. Unsigned networks at soft-threshold powers 5, 6, 6 and 9 were converted to topological overlap, clustered (ward.D2) and cut with cutreeDynamic (deepSplit = 3, minimum module size 30), giving 112 modules (22 to 32 per library). The pseudoreplicates (each cluster and library split into two halves) belong to the differential expression analysis, not to WGCNA. Aggregated gene sets (AGs): for each module the 50 genes with the highest module membership above 0.7 (signedKME) were kept, and the AG of a cluster is the union over the modules assigned to it (57 cluster-specific and 55 mixed modules, covering 26 clusters). Because each condition is one pooled library, the modules are hypotheses about co-expression across clusters.

**Supplementary Table 45. WGCNA design per condition.** Provided in Supplementary_Tables_1-61.xlsx, sheet Table 45.

Each module was tested for preservation in the other three libraries (modulePreservation; 200 permutations; modules above 400 genes subsampled; Zsummary above 10 strong, 2 to 10 weak to moderate, below 2 none). For the 13 modules behind AG35.0, AG35.1, AG45 and AG27, 5 of 39 tests gave 10 or more, 29 gave 2 to 10 and 5 gave below 2, all five from the two pre-LD modules of AG35.1 specific to AVP (blue and darkgreen). Across all modules the shares were 57%, 31% and 12%. Modules of AG45 exist only in post-LD libraries. Stability was the percentage of the genes of a module falling into one module after the whole pipeline was re-run without one cluster: for the 13 modules the median was 60% to 100% when an unassigned cluster was removed (90% for all modules) and 28% to 88% when an assigned cluster was removed, so modules defined by one cluster lose coherence without it. Zsummary depends on module size, and each network has 54 samples from one library.

**Supplementary Table 46. Preservation and stability of the modules that build the aggregated gene sets.** Provided in Supplementary_Tables_1-61.xlsx, sheet Table 46.

**2.2 TF-target response** (Supplementary Tables 47 to 51). In SST-MR and AVP, bPAC+ animals had more DE genes, DE TFs, DE targets and TF-target pairs than controls and a higher TF out-degree (median 50, 31 and 17 against 4, 9 and 11 DE targets per TF; paired Wilcoxon $p < 0.0001$, $< 0.0001$ and 0.19). Network density was not higher in bPAC+ animals (0.46 versus 0.61, 0.59 versus 0.65, 0.56 versus 0.71). This reflects which targets are counted, because density and co-regulation were similar when the most significant bPAC+ targets were matched in number to the control targets (Supplementary Table 51). Control DE targets were retained in bPAC+ animals (100%, 73%, 82%), and bPAC+-specific DE genes outnumbered control-specific ones in SST-MR (75 versus 0) and AVP (39 versus 6) but not robustly in AVP-CRH (10 versus 3; lost at adjusted $p < 0.05$). The networks are thus expanded, not denser. Limits: the networks are predicted, each is one pooled pseudobulk run, the DE sets depend on the thresholds (nominal $p < 0.001$ for AVP), and the input tables are filtered. Generic graph metrics of ten-TF subnetworks were unstable against the null model and are not used.

**Supplementary Table 47. DE TFs and DE target genes after LD in bPAC+ and control animals (Fig. 4g–i)**. Provided in Supplementary_Tables_1-61.xlsx, sheet Table 47.

**Supplementary Table 48. Shared and genotype-specific DE genes, DE TFs, DE targets and TF-DE-target pairs**. Provided in Supplementary_Tables_1-61.xlsx, sheet Table 48.

**Supplementary Table 49. Robustness of the DE gene and DE TF counts to stricter thresholds.** Provided in Supplementary_Tables_1-61.xlsx, sheet Table 49.

**Supplementary Table 50. Degree distributions of the TF-DE-target networks (directed bipartite graph, edges from the Fig. 4g–i matrices).** Provided in Supplementary_Tables_1-61.xlsx, sheet Table 50.

**Supplementary Table 51. Density, degree and TF co-regulation at matched size.** Provided in Supplementary_Tables_1-61.xlsx, sheet Table 51.

**2.3 Differential-expression threshold (Supplementary Data 21).** At adjusted $p < 0.05$, 263 of the 382 DEGs of Supplementary Data 11 (69%) are retained (82%, 67%, 58% and 90% for the four contrast types). In SST-MR, 69 of the 80 LD-DEGs used for network inference (86%) are retained, including the five IEG-signature DEGs (*fkbp5, itm2cb, fosl2, fosaa, fosab*) and *npffr2a, ptp4a2b* and *sat1a.2* (*sat1a.2* q = 3.0e-05 in the ANANSE input and 0.049 in the pairwise model of Supplementary Data 11). In AVP *ptp4a2b* and *sat1a.2* are retained; in AVP-CRH *sat1a.2* is not (q = 0.060).

**2.4 Weighted binding of the TF-target edges (Fig. 4g–i).** The ANANSE interaction score of a TF-target pair combines the predicted binding of the TF in the enhancers of the target (weighted binding, 0 to 1) with the expression of the TF and of the target, so it can be raised by expression alone: across all edges of the post-LD networks the interaction score correlated with weighted binding (Spearman rho = 0.62 to 0.65) and with target expression (rho = 0.65 to 0.67). We therefore read the weighted binding of the edges of the Fig. 4g–i matrices (164 to 1,778 edges per network; all are present in the networks with the same interaction score). Weighted binding was high for these edges: the median was 0.99 versus 0.95 in SST-MR (control versus bPAC+), 0.96 versus 0.96 in AVP and 0.99 versus 0.98 in AVP-CRH, at least 0.5 for 98% to 100% of the edges and at least 0.8 for 88% to 100%. The edges that reach the IEG targets (*npas4a*, *fosaa*, *fosab*, *fosb*, *fosl2*, *egr1*, *egr4*, *nr4a1*, *jund*, *btg2*, *plk2b*, *itm2cb*) had a median weighted binding of 0.98 in every network, and the medians of the two genotypes differed by less than 0.01 (Mann-Whitney test on edges, which are not independent: $p = 0.0004$ in SST-MR, 0.18 in AVP, 0.84 in AVP-CRH; given as description only). The edges of the matrices are therefore supported by predicted binding and are not explained by expression alone. Convergence on the IEGs, measured as the fraction of the TFs of the matrix with an edge to an IEG target, was similar in the two genotypes by interaction score (control versus bPAC+: 0.57 versus 0.54 in SST-MR, 0.71 versus 0.70 in AVP, 0.71 versus 0.62 in AVP-CRH) and by weighted binding of at least 0.8 (0.48 versus 0.51, 0.67 versus 0.67, 0.71 versus 0.62). What increased in the bPAC+ networks was the number of IEGs among the targets (3 versus 10 in SST-MR, 5 versus 9 in AVP, 5 versus 6 in AVP-CRH, control versus bPAC+); in AVP-CRH the same five IEGs (*npas4a*, *egr1*, *egr4*, *btg2*, *plk2b*) were targets in both genotypes. The main text therefore describes the bPAC+ networks as reaching more IEGs, and not as converging more strongly on them. Limits: weighted binding is a model score derived from motif and enhancer signal, not a measured binding; at the IEG promoters it is close to its maximum and has little range; each network derives from one pooled pseudobulk run. Code and values: C1_weighted_binding_matrix_edges.py and C1_weighted_binding_network_wide.py with their csv outputs.

### Supplementary Note 3. Basal (pre-LD) chromatin state: snATAC-seq of SST-MR (cluster 45:*sst1.1*+) and CUT&RUN of the mesopreoptic area

3.1 Question. Is chromatin accessibility in SST-MR already different between dGC-OE and control animals before the adult LD challenge? A pre-existing difference is the criterion for "priming" in the manuscript.

3.2 Data and pseudobulk result (Supplementary Data 11). Pre-LD nuclei of SST-MR: 57 dGC-OE and 69 control nuclei (the nuclei of SST-MR in the two pre-LD libraries, Supplementary Data 20). Before LD, SST-MR had no DEG at adjusted $p < 0.1$ and two DARs at nominal $p < 0.05$, neither significant after adjustment. Milo found no differentially abundant neighbourhood in SST-MR, AVP and AVP-CRH (clusters 45:*sst1.1*+, 35.1:*avp*+ and 35.0:*crhb/avp*+) in any contrast.

3.3 Per-peak comparison and its power. At 57 versus 69 nuclei a per-peak test detects only near-binary differences (Supplementary Table 52). A realistic change in detection rate (0.20 to 0.35) would need about 600 nuclei per group at a Bonferroni threshold. The per-peak result is therefore inconclusive, not negative.

**Supplementary Table 52. Exact Fisher power (80%) for 57 versus 69 nuclei.** Provided in Supplementary_Tables_1-61.xlsx, sheet Table 52.

3.4 CUT&RUN: design and processing. H3K4me1 and H3K27ac were profiled in two biological replicates, and H3K27me3 (positive control) and IgG (negative control) in one reaction per group (nuclei of the two replicates combined), in the micro-dissected mesopreoptic area of 13-month-old female bPAC- and bPAC+ fish before and after LD (tissue of 15 fish per sample; 24 reactions; Methods). Peaks present in both replicates of a group were merged across groups, and 129,669 H3K4me1 and 83,082 H3K27ac peaks were tested with DESeq2 (Supplementary Data 15, sheet summary).

3.5 Normalisation. The primary analysis uses DESeq2 median-of-ratios size factors (poscounts), which detect peak-specific changes relative to the other peaks of a reaction. E. coli spike-in DNA was added in equal amounts to all reactions, but equal numbers of nuclei per reaction could not be guaranteed. Spike-in scaling adds one factor per sample and therefore shifts all peaks of a group together (median log2FC 1.2 to 1.9 for bPAC+ against bPAC- fish after LD), a shift that is confounded with input and was not interpreted. IgG-subtracted counts gave additional calls at low-count peaks. The counts of all normalisations are in Supplementary Data 15 (sheet summary).

3.6 Marks at the accessible regions of the clusters. Of the accessible regions of SST-MR, AVP and AVP-CRH (31,095, 28,210 and 23,806 regions), 90.5%, 91.2% and 91.9% overlapped an H3K4me1 or H3K27ac peak (Supplementary Data 15, sheet accessible regions). Of the H3K4me1 peaks, 47.1% did not overlap an H3K27ac peak (H3K4me1-only). H3K4me1-only peaks overlapped the accessible regions of the three clusters less often than H3K4me1 peaks with H3K27ac, also after matching for width and signal (10 x 10 strata covering 99% of the peaks; 14.3% versus 35.0%; Mantel-Haenszel odds ratio 3.4), so H3K4me1-only elements are mostly closed in these clusters or used by other cell types.

3.7 Genotype differences. Before LD, 149 H3K4me1 peaks and 69 H3K27ac peaks differed between genotypes (0.11% and 0.08%; adjusted $p < 0.05$, $|\text{log2FC}| \geq 1$; Supplementary Data 15, sheets summary and differential peaks). Of these, 146 of 149 and 68 of 69 kept their direction after LD (Spearman $\rho = 0.92$ and 0.91; 85 and 32 were also significant after LD). LD changed 7 H3K4me1 peaks in bPAC- fish (all higher after LD), none in bPAC+ fish and one H3K27ac peak in bPAC+ fish. One H3K4me1 peak and no H3K27ac peak showed a genotype x LD interaction. Of the pre-LD H3K4me1 peaks, 95 (63.8%) were H3K4me1-only, against 47.1% of the non-differential peaks. The differential peaks were weaker (baseMean 48 versus 76), and peaks of the same width and signal are H3K4me1-only in 64.8% of cases, so the excess reflects signal strength rather than genotype. Differential H3K4me1 peaks overlapped the accessible regions of the clusters less often than non-differential peaks (22 of 149, 14.8%, versus 25.7%; odds ratio 0.50, $p = 0.002$), but the odds ratio was 0.80 after matching for H3K27ac co-occupancy, width and signal, so the depletion is mostly a composition effect (Supplementary Data 15, sheet overlap). Differential H3K27ac peaks were not depleted (28 of 69, 40.6%, versus 37.6%; odds ratio 1.13, $p = 0.62$). In the accessible regions of the clusters, the direction of the differential peaks agreed with the bPAC+/bPAC- ratio of pseudobulk accessibility at chance level (H3K4me1 12 of 18, 6 of 15 and 12 of 15 peaks in SST-MR, AVP and AVP-CRH; H3K27ac about 50%; Supplementary Data 15, sheet accessibility). No differential peak lay within 20 kb of a cluster DEG. Of the differential peaks in the accessible regions, 6 of 22 (H3K4me1) and 7 of 28 (H3K27ac) also differed in the same direction in IgG or H3K27me3 and are probably genomic rather than histone-mark differences (Supplementary Data 15, sheet genotype check).

3.8 ANANSE gene sets. The ANANSE comparisons are post-LD versus pre-LD within each genotype. For each cluster, the 10 TFs with the highest influence in each genotype, their targets and their targets among the LD-DEGs were split into bPAC+-specific, shared and control-specific sets (AVP has no control network, all influence scores being 0, so all its bPAC+ sets are bPAC+-specific). acute stress-induced DEGs were split into those induced only in bPAC+ fish and those induced in both genotypes (Supplementary Data 15, sheet ANANSE sets). Because log2FC depends on peak strength and ANANSE targets carry strong peaks, gene scores used log2FC corrected for baseMean (50 bins), and sets were tested against 2,000 random gene sets matched for the number of peaks per gene. Peak-level tests were not used because the peaks of a gene are not independent (Supplementary Data 15, sheet set tests). Before LD, the TF genes did not differ (bPAC+-specific TFs of SST-MR +0.00, $p = 0.90$). The only differential peak near a TF gene was a lower H3K4me1 peak at *atf1* (control-specific). H3K4me1 at bPAC+-specific targets was higher in bPAC+ fish in SST-MR (+0.025, $p = 0.043$) and AVP (+0.018, $p = 0.005$) but not in AVP-CRH (+0.003), and also at genes induced by LD only in bPAC+ fish (SST-MR +0.035, $p = 0.037$; AVP +0.048, $p = 0.07$). Genes induced in both genotypes showed no shift. In AVP-CRH, shared and control-specific targets shifted as much (+0.026, $p = 0.004$; +0.025, $p = 0.10$), and H3K27ac did not change in a consistent direction. The shifts correspond to 1.4% to 3.4%, none passed the false discovery rate (smallest q 0.16), and no ANANSE target had a differential peak before LD. After LD, H3K27ac at bPAC+-specific targets was slightly higher in bPAC+ fish in all three clusters (SST-MR +0.038, $p = 0.022$; AVP +0.023, $p = 0.030$; AVP-CRH +0.037, $p = 0.025$), but not at shared or control-specific targets. In AVP and AVP-CRH this difference was absent before LD. Across all sets only three ANANSE genes had a differential peak (*slc24a3*, *si:dkey-172j4.3* and *atf1*).

3.9 Loci. The genes differentially expressed between genotypes after LD (Supplementary Data 11; nine genes other than mitochondrial genes) were tested in both marks against genes with a similar number of peaks (Supplementary Data 15, sheet genotype DEG loci). *fkbp5*, a target of the bPAC+ LD network in all three clusters (shared in SST-MR and AVP-CRH, bPAC+-specific in AVP; regulated by *nr3c1*, *crema* and AP-1 factors in the DEG-TF network), was induced by LD only in bPAC+ fish in SST-MR (log2FC 3.58) and AVP (3.19) and in both genotypes in AVP-CRH (1.74 and 1.97). Before LD, 8 of the 10 H3K27ac peaks within 20 kb of *fkbp5* were higher in bPAC+ fish (locus mean +0.46, top 0.1% of genes with a similar number of peaks, approximately $p = 0.02$ after Bonferroni correction for 18 tests; after LD +0.47). The promoter peak (chr6:41,095,521-41,097,605, accessible in all three clusters) was +0.38 before LD ($p = 0.006$) and +0.25 after LD ($p = 0.055$). Eight of the 10 peaks had a log2FC above 0.1 and nine were positive, but none is significant after adjustment (Supplementary Data 15, sheet fkbp5 peaks). An element 1.5 kb upstream of the promoter (chr6:41,094,581-41,095,036; not accessible) was +0.76 and +0.91 before and after LD ($p = 0.029$ and 0.0067), and the promoter peak had an adjusted p of 0.61 before LD. The two marks differ at the promoter. The H3K4me1 peak that overlaps the promoter peak (chr6:41,096,775-41,098,478; +718 to +2,421 bp from the TSS) was unchanged before LD (log2FC -0.10, $p = 0.51$) and lower in bPAC+ fish after LD (-0.92, adjusted $p = 9 \times 10^{-6}$; below the $|\text{log2FC}| \geq 1$ cut-off), and the H3K4me1 peak at the TSS (-535 to +133 bp) did not differ (+0.33 and -0.27, adjusted $p \geq 0.9$). The H3K4me1 locus mean before LD was +0.23 (top 3% of genes with a similar number of peaks). The pre-existing difference at *fkbp5* is therefore carried mainly by H3K27ac, the active mark, with a weaker shift of H3K4me1 (8 of 11 peaks positive), and we did not test why the two marks differ in direction after LD. *hpca* and *pard6a*, the genotype DEGs of SST-MR, showed no difference before LD. *slc24a3*, a bPAC+-specific ANANSE DEG target induced by LD only in bPAC+ SST-MR cells (log2FC 2.28), has an element 6.5 kb downstream (chr13:27,216,543-27,217,312, accessible in all three clusters) with H3K27ac +0.61 before LD ($p = 0.009$, adjusted $p = 0.67$) and +1.05 after LD (adjusted $p = 0.003$). LD raised it in bPAC+ fish (+0.44, $p = 0.04$) but not in bPAC- fish (0.00), and the genotype x LD interaction was not significant ($p = 0.17$). *fkbp5* was noticed on inspection of the data, which is why all nine genes are reported.

3.10 Motifs. Known motifs were tested with HOMER in 11 cluster-assigned sets of 10 to 21 differential peaks and in 12 pooled sets (pre-LD and post-LD differential peaks combined, each peak counted once; 177 regions higher and 181 lower in bPAC+ fish for both marks; Supplementary Data 15, sheet motifs). No motif reached $q \leq 0.05$ (smallest q of the pooled sets 0.65). Motifs of the bPAC+-specific ANANSE TFs were not more frequent among peaks higher in bPAC+ fish (AP-1 13.6% versus 12.1%, EGR 1.7% versus 3.2%, NR4A 5.7% versus 7.3%, EBF 12.4% versus 12.2%).

3.11 Differential peaks and the regions used by ANANSE. ANANSE was built on 166,357 accessible regions pooled across all clusters; cluster specificity enters only through the TF binding probabilities of each of the 16 networks. Of the differential peaks ($|\text{log2FC}| \geq 1$), 73 of 149 H3K4me1 and 48 of 69 H3K27ac peaks before LD, and 123 of 225 and 40 of 60 after LD, overlapped such a region (Supplementary Data 15, sheet ANANSE overlap, part A). Of these, 58 and 45 (pre-LD) and 92 and 38 (post-LD) carried a predicted binding probability $\geq 0.5$ of a top-10 TF, and 4 and 4 (pre-LD) and 10 and 2 (post-LD) lay within 100 kb of a target of that TF in the same network (Supplementary Data 15, sheet ANANSE overlap, part B). The link at *nrg2b* is an H3K4me1 peak at the 3′ end of the gene (chr14:8,437,093-8,437,940; log2FC +1.11 after LD and +0.72 before; adjusted $p = 3 \times 10^{-4}$ and 0.26) with predicted binding of *egr1* (probability 0.82) and *sim1a* (0.61), supported by the AVP-CRH networks of both genotypes and the SST-MR bPAC+ network (Supplementary Data 15, sheet ANANSE overlap, part B). At |log2FC| ≥ 0.6 instead of ≥ 1 there were 6 H3K4me1 and 5 H3K27ac links before LD and 16 and 4 after LD (Supplementary Data 15, sheet ANANSE overlap, parts A and B), and 13 of the 20 post-LD links involved a predicted binding of a TF of the *fos, jun, egr, nr4a, crem* or *atf* families, among them the H3K4me1 peak at *fkbp5*, which was lower in bPAC+ fish (log2FC -0.92; Note 3.9); at |log2FC| ≥ 1, two of the five links with such TFs (*aplp1* and *tp53bp2b*) lay at H3K4me1-only peaks, and none lay at a gene of the neuropeptide-processing pathway. Peaks within 20 kb of an ANANSE TF or target gene are listed in Supplementary Data 15 (sheet ANANSE overlap, part C) (5 H3K4me1 and 3 H3K27ac peaks before LD and 16 and 3 after LD at |log2FC| ≥ 1). The two largest changes among them were at *pcsk1nl* (H3K4me1 chr8:7,357,767-7,358,326, +4.01 before and +3.70 after LD; H3K27ac chr8:7,384,766-7,385,799, +1.63 and +1.92); neither overlaps an ANANSE region, although *pcsk1nl* is a bPAC+-specific target in AVP. Such peaks reflect the different readouts of the two assays: CUT&RUN of bulk tissue detects H3K4me1 and H3K27ac at flanking nucleosomes, whereas the ANANSE regions are accessible chromatin called from snATAC-seq. The histone marks therefore also cover elements that the networks do not contain: of the H3K4me1 peaks that differed between genotypes (|log2FC| ≥ 1), 95 of 149 before LD and 148 of 225 after LD overlapped no H3K27ac peak (H3K4me1-only; 188 distinct peaks, 55 of them in both contrasts), and 96 of these 188 lie outside the ANANSE regions (Supplementary Data 15, sheet all differential peaks, column H3K4me1_only). The genes next to the pre-LD differential peaks group by function (Supplementary Table 53). Because the post-LD samples were taken 15 min after LD, marks at the regulatory regions of downstream genes might differ before their transcripts do. Cautions: the groups were defined after inspecting the list, the gene sets are small, and the top-10 TFs of 16 networks are pooled, so a predicted binding is frequent among all peaks; moreover, the bulk peaks cannot be assigned to SST-MR, AVP or AVP-CRH, so their link to the cluster-specific DEGs remains unconfirmed. The links are therefore candidates for cell-type-resolved tests and not evidence of regulation.

**Supplementary Table 53. Genes next to pre-LD differential peaks (adjusted $p < 0.05$, |log2FC| ≥ 0.6) that are TFs or targets of the pre-LD ANANSE networks, grouped by function.** Provided in Supplementary_Tables_1-61.xlsx, sheet Table 53.

3.12 Limits. The tissue is bulk: SST-MR, AVP and AVP-CRH are a small fraction of the preoptic cells, so cluster-specific differences are diluted and shifts of log2 0.02 to 0.05 are at the limit of detection. There are two replicates per group. Nuclei input could not be equalised, so global differences cannot be interpreted. Permutation p values vary with the random gene sets drawn (2,000 per set).

### Supplementary Note 4. Selection of transcription factors and of candidate effectors

Two selection steps are reported separately: (A) influential TFs from the ANANSE networks (Fig. 4, Supplementary Data 12) and (B) candidate effector genes for pharmacology (Fig. 5a), which are not TFs and were nominated from the acute stress-induced DEGs of SST-MR (cluster 45:*sst1.1*+; Supplementary Tables 54, 55; ranked lists in Supplementary Data 16). By log2FC the three candidates rank 19, 23 and 31 of 80, so they result from criteria iii and iv together with expression.

**Supplementary Table 54. Funnel for influential TFs (counts per step).** Provided in Supplementary_Tables_1-61.xlsx, sheet Table 54.

***Supplementary Table 55. Funnel for candidate effector genes.*** *The full ranked list is Supplementary Data 16.* Provided in Supplementary_Tables_1-61.xlsx, sheet Table 55.

### Supplementary Note 5. Behavioural re-analysis of the novel-tank and looming recordings

**5.1 Data and methods.** 79 animals were recorded in a novel tank for 5 min before LD, during the looming stimulus (2 min, 18 looms) and for 5 min after LD (237 recordings), in six groups: bPAC- with DMSO ($n = 21$), AC-263093 ($n = 9$) or GKB ($n = 3$), and bPAC+ with DMSO ($n = 20$), RF-9 ($n = 10$) or GKB ($n = 16$). Freezing and speed before and after LD were taken from the behaviour workbook after correction of its labels and duplicated rows. The corrected values agree with values recomputed from the raw EthoVision tracks (30 Hz). Other measures were computed from the tracks (freezing: frame speed below 0.2 cm/s; escape-like burst: at least two consecutive frames at 15 cm/s or faster), and distances from the bottom recorded at the lower water level were rescaled to the 500 ml tank. Loom onsets were not recorded and were inferred from the population speed response. Groups were compared with rank-sum permutation tests (Hodges-Lehmann shift and AUC with bootstrap 95% CI), within-animal changes by sign-flip permutation and proportions by Fisher exact test, with Holm adjustment within each table. All analyses are exploratory.

**5.2 Baseline (pre-LD).** No measure of locomotion, freezing, vertical position or wall proximity differed between DMSO-treated bPAC+ and bPAC- animals (p 0.26 to 0.83; Holm $p = 1.0$; Supplementary Table 56), although small differences cannot be excluded with 20 and 21 animals.

**Supplementary Table 56. Comparison of DMSO-treated bPAC+ and bPAC- animals before, during and after LD.** Provided in Supplementary_Tables_1-61.xlsx, sheet Table 56.

**5.3 During the looming stimulus (Supplementary Table 57).** Both genotypes sped up, descended towards the bottom ($p = 0.827$ between genotypes) and showed escape-like bursts. Across the 18 looms, burst probability (0.69 versus 0.61), latency (0.39 versus 0.45 s) and peak speed (18.21 versus 18.55 cm/s) did not differ ($p = 0.684$, 0.616 and 0.544), nor did habituation ($p = 0.312$). Several whole-recording measures, including freezing (4.32% versus 11.84%), were nominally lower in bPAC+ animals, but none after Holm adjustment (Holm p of 0.075 or more). bPAC+ animals therefore detected and responded to the stimulus.

**Supplementary Table 57. Stimulus-locked responses during LD.** Provided in Supplementary_Tables_1-61.xlsx, sheet Table 57.

**5.4 After LD (Supplementary Tables 56, 58, 59; Supplementary Fig. 17d–h).** Control animals froze (median 71.98% of the time; 13 of 21 for at least half the period), bPAC+ animals did not (0.67%; 3 of 20; Holm $p = 0.0083$). bPAC+ animals stayed higher in the water column (Holm $p = 0.0056$) and moved more, with similar speed while swimming ($p = 0.173$). Swimming resumed within 5 min in 18 of 20 bPAC+ and 11 of 21 control animals ($p = 0.0013$), and the freezing of control animals did not decline over the 5 min.

**Supplementary Table 58. Change from pre-LD within animals.** Provided in Supplementary_Tables_1-61.xlsx, sheet Table 58.

**Supplementary Table 59. Recovery after LD.** Provided in Supplementary_Tables_1-61.xlsx, sheet Table 59.

**5.5 Hydrocortisone and drug groups (Supplementary Tables 60, 61; Supplementary Fig. 17i–l).** In the fifth minute after the onset of hydrocortisone exposure, bPAC+ animals froze for a median of 58 s and bPAC- and wild-type animals for 0 s (bPAC+ versus bPAC-, Holm $p < 0.0001$). Drug groups were compared with DMSO-treated animals of the same genotype and, descriptively, with DMSO-treated bPAC- animals (Holm within measure). RF-9 did not restore freezing in bPAC+ animals (0.55% versus 0.67%, $p = 0.225$; Hodges-Lehmann shift -0.34 percentage points, 95% CI -3.26 to 0.19) and slightly increased mean speed (Holm $p = 0.049$). AC-263093 did not change the freezing of bPAC- animals (67.80% versus 71.98%, $p = 0.720$). In GKB-treated bPAC+ animals the response was bimodal: freezing increased after LD in 12 of 16 animals (median change +42 percentage points, against +0.4 with DMSO) and 8 of 16 froze for at least half of the period (against 3 of 20; Fisher $p = 0.034$, Holm $p = 0.168$), but median freezing did not differ significantly from DMSO-treated bPAC+ animals (42.32% versus 0.67%, $p = 0.242$), so no conclusion on an effect of GKB on freezing can be drawn. The three GKB-treated bPAC- animals are too few to interpret.

**Supplementary Table 60. Drug groups and untreated references after LD.** Provided in Supplementary_Tables_1-61.xlsx, sheet Table 60.

**Supplementary Table 61. Freezing time in the fifth minute after the onset of hydrocortisone exposure.** Provided in Supplementary_Tables_1-61.xlsx, sheet Table 61.

**5.6 Limits.** (i) Exploratory analysis of small groups (3 to 21 animals). The GKB-treated bPAC- ($n = 3$) and AC-263093 ($n = 9$) groups allow only a descriptive reading. (ii) Centre-point tracking at 30 Hz does not resolve C-start or O-bend kinematics. (iii) A single stimulus was used, loom onsets were inferred and body posture was not recorded, so response thresholds cannot be tested, latencies are relative to an inferred schedule, and subtler differences in visual processing or sensorimotor integration between the genotypes cannot be excluded. (iv) Recording sessions were not modelled.

### Supplementary Note 6. Nuclei isolation.

Nuclei were isolated from frozen tissues stored at -140°C prior to processing. Lysis Buffer (LB) and Sucrose Solution (SS) were prepared without DTT one day before use and stored at 4°C. DTT was added immediately before the procedure, and Suspension Buffer (SB) was prepared fresh on the day of use. Bulk tissue samples were homogenized in 1 mL of ice-cold LB using a 2 mL Dounce homogenizer (12 gentle strokes on ice), followed by a 5-minute incubation on ice. Nuclei were collected by centrifugation at 500 × g for 5 minutes at 4°C, then washed with 2 mL of ice-cold SB. The washed nuclei pellet was resuspended in 500 µL of SB supplemented with 0.2 U/µL RNAse inhibitor. The suspension was filtered through a 30 µm MACS SmartStrainer (Miltenyi Biotec, 130-098-458) into 2 mL tubes. To remove cellular debris, density gradient centrifugation was performed: 500 µL of the nuclei suspension was mixed with 900 µL of SS and carefully layered over 500 µL of SS in a 2 mL Eppendorf tube. This gradient was centrifuged at 13,000 × g for 45 minutes at 4°C. The resulting nuclei pellets were resuspended in 500 µL of SB, washed with an additional 200 µL of ice-cold SB, and recovered by centrifugation at 500 × g for 5 minutes at 4°C. Finally, nuclei were quantified using Trypan Blue staining.

| Reagent name | Supplier | Catalogue No |
| --- | --- | --- |
| **D-Sucrose (Molecular Biology)** | Fisher Scientific | 10638403 |
| **Calcium chloride ($CaCl_2$) anhydrous** | Sigma-Aldrich | C1016 100G |
| **Magnesium acetate ($Mg(Ace)_2$), 1M** | Alfa Aesar | J60041 |
| **UltraPure™ 0.5M EDTA, pH 8.0** | Invitrogen | 15575020 |
| **UltraPure™ 1M Tris-HCl Buffer, pH 8.0** | Fisher Scientific | 15568025 |
| **1,4-Dithiothreitol (DTT)** | Sigma-Aldrich | 348312 |
| **Triton™ X-100** | Sigma-Aldrich | T9284 |
| **UltraPure™ DNase/RNase-Free Distilled Water ($ddH_2O$)** | Fisher Scientific | 12060346 |
| **Bovine Serum Albumin (BSA)** | Sigma-Aldrich | A9647 500G |
| **PBS Phosphate-Buffered Saline 10X, pH 7.4** | Fisher Scientific | 10722497 |
| **RNasin® Plus RNase Inhibitor** | Promega | PAN2615 |

#### Lysis Buffer (LB)

| Component | Final Concentration | Amount |
| --- | --- | --- |
| **Sucrose** | 0.32 M | 5.47 g |
| **$CaCl_2$** | 5 mM | 250 µL |
| **$Mg(Ace)_2$** | 3 mM | 150 µL |
| **EDTA** | 0.1 mM | 10 µL |
| **Tris-HCl, pH 8.0** | 10 mM | 500 µL |

| | | |
|---|---|---|
| **DTT** | 1 mM | 17 µL |
| **Triton X-100** | 0.1% | 50 µL |
| **dd$H_2O$** | | Adjust to 50 mL |

##### 1.8 M Sucrose Solution (SS)

| Component | Final Concentration | Amount |
|---|---|---|
| **Sucrose** | 1.8 M | 30.78 g |
| **$Mg(Ace)_2$** | 3 mM | 150 µL |
| **DTT** | 1 mM | 17 µL |
| **Tris-HCl, pH 8.0** | 10 mM | 500 µL |
| **dd$H_2O$** | | Adjust to 50 mL |

##### 5% BSA Solution (BB)

| Component | Final Concentration | Amount |
|---|---|---|
| **BSA** | 5% | 200 mg |
| **1× PBS** | | 4 mL |
| **RNasin® Plus RNase Inhibitor (optional)** | | 2 µL / 1 mL |

##### Suspension Buffer (SB)

| Component | Amount |
|---|---|
| **5% BSA** | 400 µL |
| **10× PBS** | 400 µL |
| **dd$H_2O$** | 3.2 mL |

### Supplementary Note 7. In situ hybridisation chain reaction (HCR) in whole-mount adult zebrafish brains.

To visualize spatial transcript distributions in whole-mount adult zebrafish brains, we adapted the TRISCO method (Kanatani et al., 2024) for compatibility with adult zebrafish brains.

#### *Delipidation and Bleaching*

- Incubate samples in 100% dichloromethane (DCM; Sigma-Aldrich #270997) overnight at room temperature.
- Wash brains twice in 100% methanol for 5 minutes each.
- Bleach overnight in 5% hydrogen peroxide in methanol at 4℃.
- Wash twice again in 100% methanol for 5 minutes each.

\- Samples can be stored at −20℃ after this step.

#### *Blocking and Pre-Hybridization*

- Add polyvinyl sulfonic acid (PVSA; Sigma-Aldrich #278424) to all buffers (final concentration 0.15 mg/mL).
- Pre-warm hybridization buffer (Molecular Instruments, Inc.) at 37℃ for at least 30 minutes.
- Incubate samples in 50% formamide wash buffer (Molecular Instruments) at room temperature until the tissue sinks.
- Incubate overnight at 37℃ in 50% formamide hybridization buffer with gentle rotation (20 rpm).

#### *DNA Probe Hybridization*

- Transfer samples into 400 µL of 50% hybridization buffer containing 4 pmol/mL of each probe (per two brains). Probe concentration may be adjusted empirically.
- Incubate for 2 days at 37℃ with rotation (20 rpm).

#### *Post-Hybridization Washes*

- Pre-warm 50% formamide wash buffer to 37℃.
- Wash samples four times for 15 minutes each in 50% formamide wash buffer at 37℃.
- Wash twice for 5 minutes at room temperature in 5× SSCT (5× SSC with 0.1% Tween-20).

#### *In situ HCR*

- Incubate samples in amplification buffer overnight at 4℃.
- Prepare hairpins h1 and h2 (60 pmol/mL each, HCR™ Amplifier (v3.0), Molecular Instruments, CA, USA) by snap-cooling: heat to 95℃ for 90 seconds, then cool for 30 minutes in the dark. Hairpins must be snap-cooled in separate tubes.
- Prepare the hairpin working solution by adding snap-cooled h1 and h2 to 500 µL amplification buffer.
- Replace the pre-amplification buffer with the hairpin solution.
- Incubate samples for 2 days at 4℃ in amplification buffer containing 36 pmol/mL fluorescently labeled hairpins.

#### *Tris-HCl Wash*

- Wash samples three times for 1 hour each in 5× SSCT at room temperature.

- Wash three times in 500 mM Tris-HCl (pH 7.0): twice for 1 hour at room temperature, followed by an overnight wash at 4℃ to remove residual detergents and PVSA.

##### ***Organic Solvent Tissue Clearing***

- Dehydrate samples in 100% methanol three times (two 1-hour washes at room temperature, followed by overnight incubation at 4℃).
- Rinse in 66% DCM / 33% methanol for 5 minutes.
- Incubate twice for 10 minutes each in 100% DCM.
- Transfer samples to dibenzyl ether (DBE) and incubate for at least 2 hours; replace DBE once if enhanced clarity is required.
